# Development of the Non-covalent SARS-CoV-2 Main Protease (M^pro^) Inhibitor MWAC-4188

**DOI:** 10.64898/2026.12.21.775933

**Authors:** Jyoti Vishwakarma, Agnieszka Dabrowska, Renee Delgado, Peter I. Dosa, Ramkumar Moorthy, Davide Deodato, Alessandra Del Tito, Christophe Salome, Ashley Cuell, Seyed Arad Moghadasi, Rahul Basu, Girish Bisht, Rayhan G. Biswas, Rahul Dadabhau Kardile, Katalin Toth, Michael D. Cameron, Thomas Bannister, Ke Shi, Morgan A. Esler, Patricia C. Hernandez, Yingze Wang, Teresa Head-Gordon, Rommie E. Amaro, Adam Gilbertsen, Ryan A. Langlois, Srinivas Chamakuri, Divyasha Saxena, Martin M. Matzuk, Timothy Palzkill, Jian Zheng, Shaun K. Olsen, Alexander B. Taylor, Shuo Zhou, Daohong Zhou, Hideki Aihara, Vincenzo Summa, Damian W. Young, Reuben S. Harris, Daniel A. Harki

## Abstract

Severe Acute Respiratory Syndrome Coronavirus-2 (SARS-CoV-2, SARS2) main protease, M^pro^, is an ideal drug target because it is required to process the viral polyprotein into functional subunits required for pathogenesis. However, current M^pro^ drugs have liabilities, including efflux (nirmatrelvir) and resistance (ensitrelvir). DNA-encoded library screening identified MWAC-1871 that inhibits M^pro^ enzymatic activity with sub-micromolar potency. Hit-to-lead optimization studies guided by X-ray co-crystal structures and computation afforded an optimized analogue, MWAC-4188, which possesses improved biochemical and cellular potency (IC_50_ = 27 nM; EC_50_ = 23 nM) and antiviral activity (EC_50_ = 120 nM, with recombinant-attenuated SARS-CoV-2, raSARS2-M^pro^-H132). Ritonavir co-dosing further increases antiviral potency (EC_50_ = 23 nM with raSARS2-M^pro^-H132). Pharmacokinetics profiling revealed oral bioavailability (58 %F) and *in vivo* potency in SARS-CoV-2-infected mice (36-fold reduction in lung viral load at 25 mg/kg p.o.). Altogether, MWAC-4188 exhibits strong antiviral activity and is a candidate for further development as a next-generation coronavirus drug.

**Graphical Abstract:** 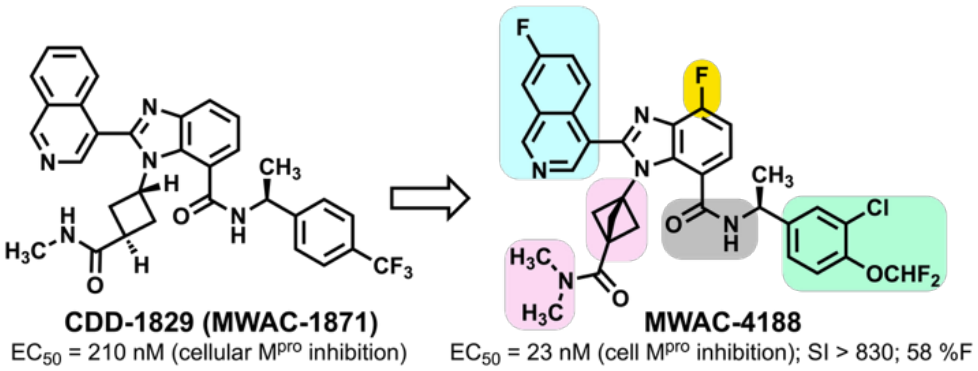

## Introduction

Over centuries, the human population has been impacted by persistent viral infections, periodic outbreaks, and pandemics. In recent years, Severe Acute Respiratory Syndrome Coronavirus (SARS-CoV, SARS1), Middle East Respiratory Syndrome (MERS), and Severe Acute Respiratory Syndrome Coronavirus-2 (SARS-CoV-2, SARS2), as well as by less clinically severe infections with related human coronaviruses (HCoV-NL63, HCoV-229E, HCoV-OC43 and HCoV-HKU1) have circulated to varying degrees.^1^ From 2019-present, SARS2 has caused >7 million deaths worldwide, and it continues to plague the human population through debilitating symptoms (long-COVID) and recurrent infections with modest to severe cold-like symptoms and billions of sick days of lost productivity (https://data.who.int/dashboards/covid19).

Pathogenic SARS2 infection requires viral polyproteins to be cleaved precisely by the viral papain-like protease (PL^pro^, Nsp3) and the main protease (M^pro^, 3C-like protease – 3CL^pro^, Nsp5).^2, 3^ PL^pro^ has three and M^pro^ has eleven distinct polyprotein cleavage sites, which makes both enzymes ideal targets for antiviral drugs. The first FDA-approved treatment for COVID-19, Paxlovid, is comprised of a covalent M^pro^ inhibitor (nirmatrelvir) augmented with a cytochrome P450 and efflux pump inhibitor (ritonavir).^4, 5^ Ensitrelvir (Xocova; first approved in Japan) is available in the United States for post-exposure prophylaxis of COVID-19,^6, 7^ and other M^pro^ inhibitors are at various stages of development.^8^ Moreover, an ever-present concern is the durability of each inhibitor with respect to viral genetic variation. For instance, a single amino acid change can confer strong resistance to ensitrelvir, with no significant fitness penalty for the virus.^9, 10^ Thus, next-generation M^pro^ inhibitors must be designed to have not only high potency, but also resistance profiles that are more durable to single amino acid substitution mutations.

We previously leveraged a DNA-encoded library (DEL) screen to identify a SARS2 M^pro^ inhibitor, CDD-1829 (MWAC-1871), which has mid-nanomolar potency in biochemical assays, but only micromolar activity in antiviral assays (**Figure 1**).^11^ Here, we report the results of a structure-guided hit-to-lead optimization campaign that yielded the non-covalent SARS2 M^pro^ inhibitor MWAC-4188, which exhibits low-nanomolar M^pro^ inhibitory potency in biochemical and cellular assays, targets live SARS2 in cell culture with good potency, has a >100x selectivity index (SI), and possess oral bioavailability and activity in a murine model of SARS2 infection. Further mechanistic studies of MWAC-4188 co-dosed with the CYP3A4 inhibitor ritonavir demonstrated that the compound is an exceptionally potent, non-covalent SARS2 M^pro^ inhibitor with potency that surpasses that of the covalent inhibitor nirmatrelvir under the same assay conditions (EC_50_: 23 nM *versus* 51 nM).

**Figure 1.**
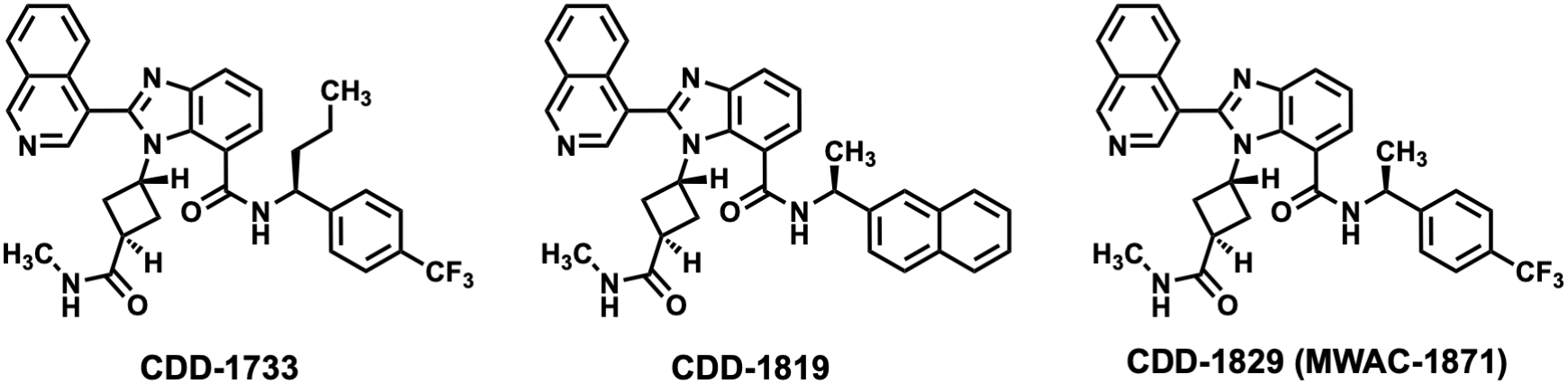
Previously reported SARS2 inhibitors identified from DNA-encoded library (DEL) screening and preliminary optimization studies. CDD-1829/MWAC-1871 is a first-generation analogue of a DEL screening hit.

## Results and Discussion

CDD-1829 (MWAC-1871) was identified through a DEL screen.^11^ We initiated a SAR campaign around MWAC-1871 to interrogate ligand-M^pro^ interactions that were observed in the reported X-ray structure,^11^ and to improve physiochemical and ADME/PK properties to enable *in vivo* efficacy. Our ligand-optimization strategy provided a preliminary SAR profile on all parts of MWAC-1871 except the central benzimidazole, which was held constant given its buried location in the active site and the synthetic tractability of benzimidazole analogues. MWAC-1871 and related analogues (*i.e.,* north, south, east, and west modifications) were synthesized (**Scheme 1**) through three sequential steps consisting of (i) amidation and (ii) SNAr reactions, with the central benzimidazole synthesized using a (iii) reductive cyclization.^11^

**Scheme 1.**
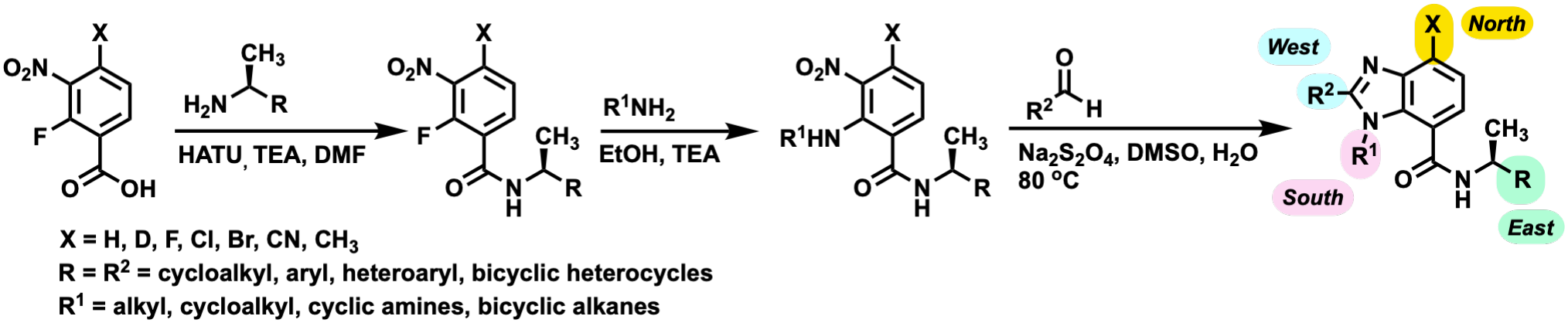
General strategy for the synthesis of various M^pro^ inhibitor analogues.

### Southern Modifications of MWAC-1871

Initial optimization efforts focused on the south side of MWAC-1871, which was guided by a 2.45 Å co-crystal structure of MWAC-1871 with M^pro^ (**Figure 2**; **Table S1**). The corresponding polder omit map for MWAC-1871 is shown in **Figure S1**. Analysis of the structure reveals a conserved network of polar and hydrophobic interactions within the active site. The isoquinoline nitrogen forms an essential H-bond with H163, and the benzimidazole nitrogen contacts the backbone NH of G143 and catalytic C145. The ligand carbonyl oxygen forms a H-bond with the backbone NH of E166, and the overall interaction is also supported by several hydrophobic contacts (M49, M165, and L27). The trifluoromethyl group extends toward the outer edge of the binding pocket, forming close contacts with Q189 and the R188 backbone carbonyl oxygen. Taken together, these interactions stabilize MWAC-1871 across the S1, S2, and oxyanion-hole regions of M^pro^.

**Figure 2.**
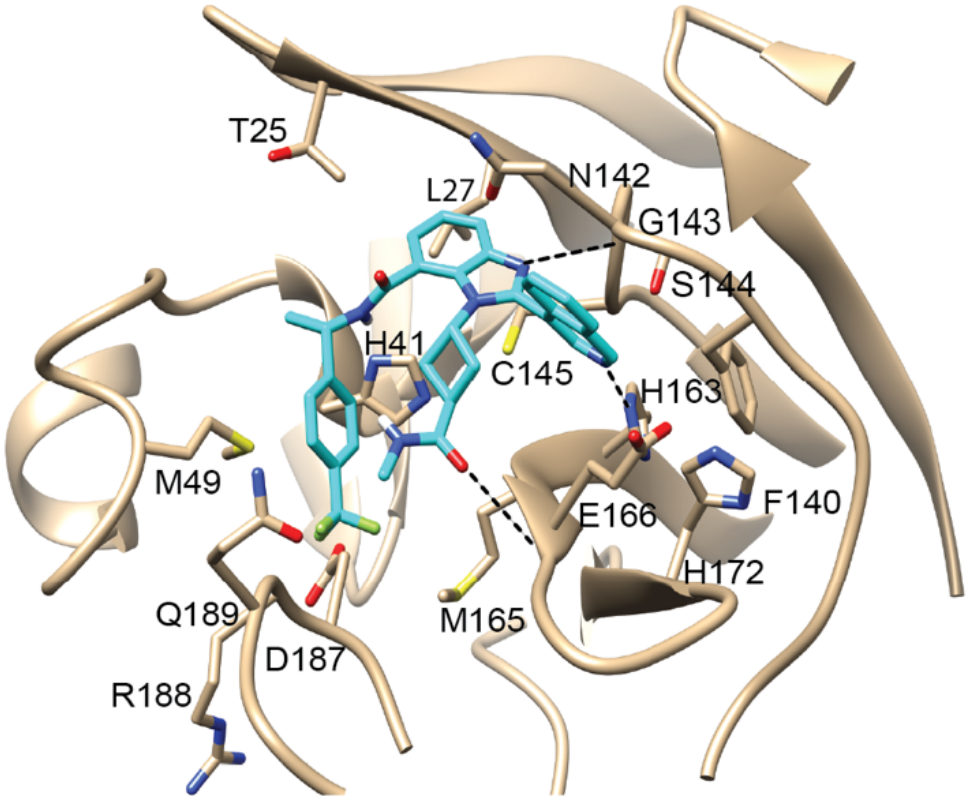
X-ray crystal structure of MWAC-1871 (PDB: 38EH) bound in the active site of M^pro^. The protein and selected active site residues are shown in tan and MWAC-1871 in cyan. Hydrogen-bonding and other polar interactions are indicated by black dashed lines. Oxygen, nitrogen, sulfur, and fluorine atoms are colored red, blue, yellow, and green, respectively.

To initiate southern modifications, we began by replacing the *trans-*cyclobutane of MWAC-1871 with saturated ring systems of similar size and composition using amine-containing building blocks from SpiroChem (SpiroKit 2). Evaluation of these new analogues for biochemical M^pro^ inhibition (biochemical dose response, BDR) and cellular M^pro^ inhibition using the reported gain-of-signal (GoS) luminescence-based assay^12^ resulted in the conclusion that terminal *t*-butylcarbamates (MWAC-2087, -2089), 6-membered ring systems (MWAC-2089, -3073, -3119), bicyclo[2.1.1]hexanes (MWAC-2478, -2490), azetidines (MWAC-2992, -2993), and pyrrolidines (MWAC-2994, -3070, -3072) were either not tolerated or conferred diminished potency versus MWAC-1871 (**Table 1**). *Trans-*cyclobutanes were preferred over *cis-*cyclobutanes (BDR: 44 nM for MWAC-2090 *versus* 1400 nM for MWAC-2783) and bicyclo[1.1.1]pentane (BCP) ring systems were equipotent-to-superior to *trans-*cyclobutanes and offered the additional benefit of removing a stereochemical element, with compounds such as MWAC-2941 exhibiting good inhibition of M^pro^ in biochemical (BDR: 59 nM) and cellular (GoS: 460 nM) assays; an 8- and 2-fold improvement in biochemical and cellular potency, respectively, versus MWAC-1871. BCPs are frequently employed as an isostere for *para-*substituted benzenes and can offer enhanced pharmacokinetic and physiochemical properties.^13, 14^ Therefore, we prioritized *trans-*cyclobutanes and BCPs on the south side of the molecule for future analogues.

**Table 1.** Structure-Activity Relationships for Benzimidazole *N*1 (South Side) Modifications^a^.

| **MWAC-** | **BDR (nM)** | **GoS (nM)** | **MWAC-** | **BDR (nM)** | **GoS (nM)** |
|---|---|---|---|---|---|
| **1871** | 530 ± 50 | 920 ± 190 | **2478** | >100000 | >100000 |
| **2087** | >100000 | >100000 | **2480** | 1400 ± 200 | 7000 ± 650 |
| **2088** | >100000 | >100000 | **2993** | 2300 ± 50 | 2900 ± 100 |
| **2089** | >100000 | >100000 | **2992** | 6000 ± 600 | 9500 ± 500 |
| **2481** | 740 ± 82 | 2100 ± 350 | **2994** | 41000 ± 4500 | >100000 |
| **2090** | 44 ± 6.5 | 220 ± 65 | **3072** | >100000 | >100000 |
| **2783** | 1400 ± 50 | 8000 ± 510 | **3071** | >100000 | >100000 |
| **2091** | 52 ± 3.5 | 580 ± 120 | **3070** | >100000 | >100000 |
| **3063** | 840 ± 40 | >100000 | **3119** | >100000 | 13000 ± 760 |
| **2092** | 40 ± 12 | 180 ± 20 | **3073** | >100000 | >100000 |
| **2941** | 59 ± 7.9 | 460 ± 55 |  |  |  |

<sup>a</sup> BDR = Biochemical Dose Response assay; GoS = Gain of Signal cellular assay. Data are presented as mean ± SEM from at least 2 independent biological replicates, each done in at least technical duplicate.

### Eastern Modifications to MWAC-1871

The eastern benzamide of MWAC-1871 (cLogD = 4.5; CDD Vault calculation) was next interrogated to determine if other aromatic systems could retain M^pro^ inhibitory potency but reduce molecular size and lipophilicity. A cursory analysis of the *para*-trifluoromethylbenzene binding pocket in the MWAC-1871 co-structure (**Figure 2**) suggested that functionalized 5- and 6-membered arenes, as well as some larger systems, should be accommodated for ligand binding. Consequently, we synthesized a small library of eastern analogues using benzylic amines and related heterocycles, including two saturated systems, that would afford MWAC-1871 analogues that retained the *S*-CH_3_ (benzylic in MWAC-1871). Surprisingly, nitrogen-containing ring systems (*e.g.,* pyridine (MWAC-3129), pyrimidine (MWAC-3130), imidazopyridine (MWAC-3706), imidazole (MWAC-3133), benzimidazole (MWAC-3131), and thiazole (MWAC-3132)) were all disfavored for biochemical M^pro^ inhibition (BDR: 1.4 to >100 µM *versus* 530 nM for MWAC-1871; **Table 2**) and cellular M^pro^ inhibition (GoS: 6.9 µM to >100 µM *versus* 920 nM for MWAC-1871). The saturated 3-aminoquinuclidine analogue, MWAC-3127, performed better than other *N*-containing aromatic systems for biochemical inhibition of the enzyme (BDR: 1.7 µM), but was inactive in the GoS assay. Movement of the trifluoromethyl group to the *meta*-position was well-tolerated (MWAC-3077, BDR: 390 nM, GoS: 1100 nM), which suggests that vector is amenable for functionalization. In addition, conversion of the *para*-trifluoromethyl to either a *para*-trifluoromethoxy (MWAC-1872, BDR: 380 nM, GoS: 720 nM, cLogD = 4.8), *para*-difluoromethoxy (MWAC-3078, BDR: 430 nM, GoS: 1300 nM, cLogD = 4.3), or *meta*-difluoromethoxy (MWAC-3079, BDR: 760 nM, GoS: 2000 nM, cLogD = 4.4) were all tolerated. In sum, the difluoromethoxy modification was preferred as it slightly reduces lipophilicity (cLogD = 4.3 for MWAC-3078 *versus* 4.5 for MWAC-1871) and was carried forward in future analogues.

**Table 2.** Structure-Activity Relationships for Benzimidazole 7-Carboxamide (East Side) Derivatives^a^.

| **MWAC-** | **BDR (nM)** | **GoS (nM)** |  | **MWAC-** | **BDR (nM)** | **GoS (nM)** |
|---|---|---|---|---|---|---|
| **1871** | 530 ± 50 | 920 ± 190 |  | **3129** | 20000 ± 10 | >100000 |
| **1872** | 380 ± 90 | 720 ± 250 |  | **3130** | 17000 ± 2500 | > 100000 |
| **2488** | 750 ± 10 | 5900 ± 450 |  | **3609** | 27000 ± 3000 | > 100000 |
| **2781** | 8200 ± 1100 | 29000 ± 3000 |  | **3706** | 25000 ± 70 | > 100000 |
| **3077** | 390 ± 10 | 1100 ± 90 |  | **3132** | > 100000 | >100000 |
| **3078** | 430 ± 30 | 1300 ± 180 |  | **3133** | 19000 ± 4500 | >100000 |
| **3079** | 760 ± 40 | 2000 ± 85 |  | **3131** | 7300 ± 2100 | 19000 ± 1900 |
| **3123** | >100000 | 6900 ± 690 |  | **3126** | > 100000 | 6500 ± 650 |
| **3128** | 1400 ± 350 | 15000 ± 1200 |  | **3127** | 1700 ± 350 | >100000 |

<sup>a</sup> BDR = Biochemical Dose Response assay; GoS = Gain of Signal cellular assay. Data are presented as mean ± SEM from at least 2 independent biological replicates, each done in at least technical duplicate.

### Western Modifications to MWAC-1871

The western isoquinoline of MWAC-1871 was the most difficult region of the inhibitor to optimize. The isoquinoline nitrogen engages in an essential H-bond to H163 of M^pro^ and removal of that electrostatic interaction ablates all inhibitory activity (*e.g.,* MWAC-3291, BDR, GoS >100 µM; **Table 3**). A second design element is that the isoquinoline is not co-planar with the benzimidazole when bound to M^pro^, but rather, rotated 59 degrees out of co-planarity (**Figure 2**). We initially investigated pyrimidine and pyridine systems that present nitrogen similarly as MWAC-1871 to enable H-bonding to H163, but with the anticipation that these smaller aromatic systems with reduced molecular weights would also afford an improvement in reduced lipophilicity (*e.g.,* MWAC-1870, -2544, -2749, -2751, -2752, -3289, -3422; cLogD = 0.5 - 3.5). Surprisingly, modest-to-no inhibitory activity was observed in biochemical and cellular assays for all compounds (BDR > 3.2 µM; GoS > 4.9 µM). Thiazole (MWAC-2545) and oxazole (MWAC-2546) analogues, as well as fully saturated (and diastereomeric) 2-pyrrolidinones MWAC-2995 and -2996 were also inactive in both M^pro^ biochemical and cellular inhibition assays. During these optimization studies, we decided to prepare analogues with the southern moiety consisting of a saturated alkane linker to the terminal methylamide. Our justification for moving away from the *trans*-cyclobutane was that reducing conformational rigidity of a portion of the inhibitor may ultimately assist in identifying a more favorable western heterocyclic system by adding conformational flexibility. Accordingly, most analogues in this series utilized this design feature.

**Table 3.**
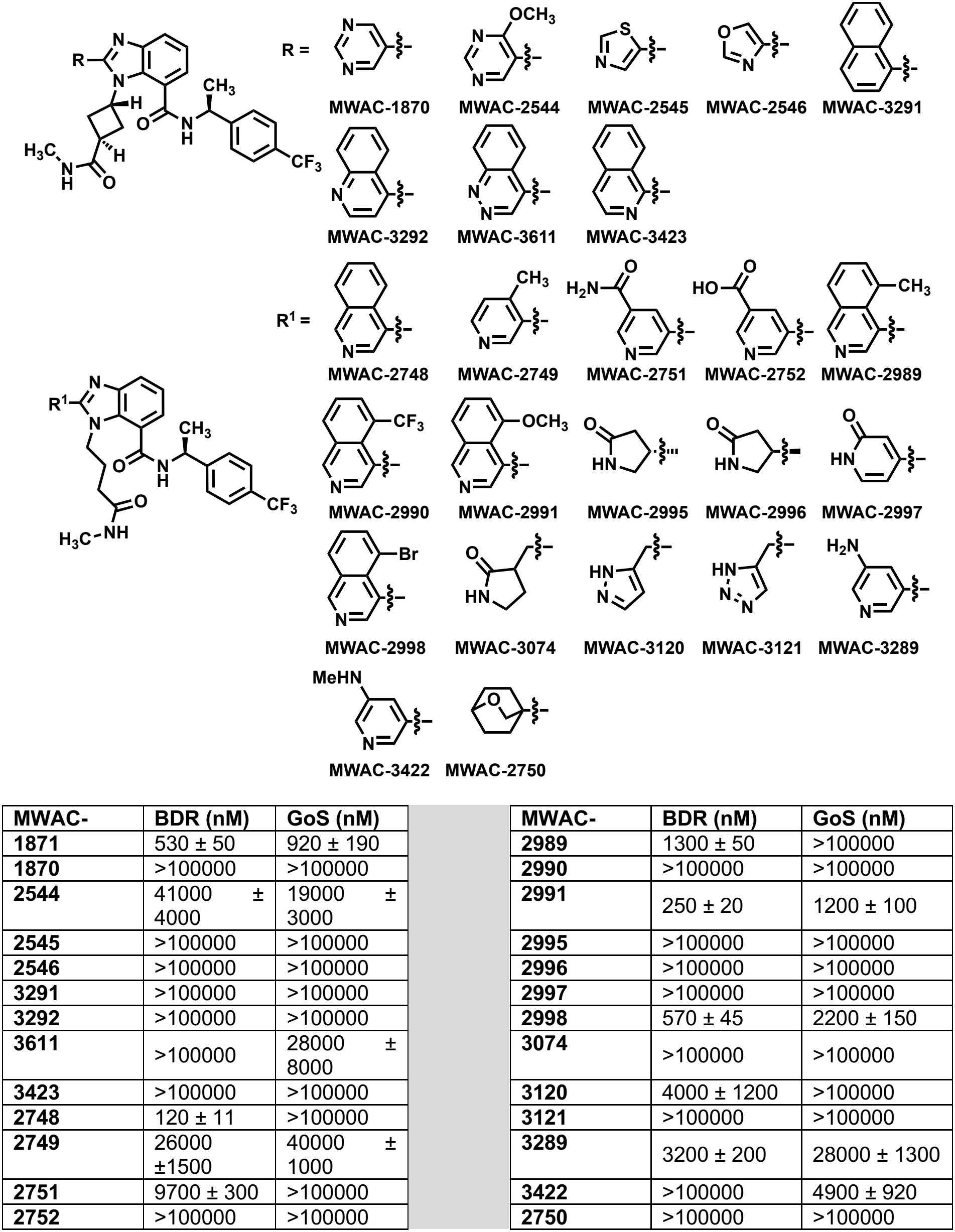
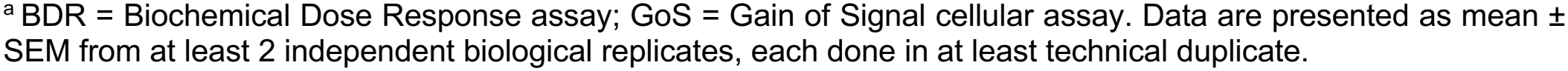
Structure-Activity Relationships for 2-Benzimidazole (West Side) Modifications^a^.

We next hypothesized that incorporation of a methylene spacer between the core benzimidazole and 5-membered saturated or unsaturated *N*-containing heterocycles may yield favorable binding interactions; however, those compounds (*e.g.,* MWAC-3074, -3120, and -3121) were inactive in both M^pro^ inhibition assays with the exception of modest M^pro^ biochemical inhibition by MWAC-3120 (BDR: 4.0 µM). Our final attempt at optimizing the western isoquinoline at this initial stage focused on conformational pre-organization of the out-of-plane isoquinoline through the incorporation of 5-methyl, 5-trifluoromethyl, 5-methoxy, and 5-bromo substituents. We rationalized that steric bulk at this position of the isoquinoline would hinder σ-bond rotation between the isoquinoline and benzimidazole, thereby forcing a non-co-planar structure and possibly inducing atropisomers. Structural pre-organization of the inhibitor into its M^pro^ binding conformation would be expected to benefit the overall thermodynamic binding affinity of ligand to enzyme. Disappointingly, none of these compounds (*e.g.,* MWAC-2989, -2990, -2991, and -2998) were better than MWAC-1871 for biochemical (BDR: 250 to 100000 nM) or cellular M^pro^ inhibition (GoS: 1200 to 100000 nM). Based on these data, we carried the non-functionalized isoquinoline into the next round of analogue design.

### Back Pocket Modifications to MWAC-1871

The cutaway surface view of the X-ray co-crystal structure of MWAC-1871 reveals a back pocket at the S1′ subsite adjacent to C-4 of the central benzimidazole (**Figure 3A**), composed primarily by L27, N28, Y118, and C145 (**Figure 3B**). A rough approximation of pocket volume suggested that atoms with atomic radii similar to chlorine (or smaller) could bind and possibly improve ligand-M^pro^ affinity. Accordingly, we synthesized several analogues and found that modifications larger than fluorine prevented enzyme binding (**Table 4**). Interestingly, the fluorinated analogue, MWAC-3075, exhibited improved M^pro^ biochemical (BDR: 200 nM *versus* 530 nM for MWAC-1871) and cellular potency (GoS: 96 nM *versus* 900 nM for MWAC-1871), but exhibited a 3.5-fold decrease in M^pro^ binding affinity using our competitive fluorescence polarization binding assay (FP K_D_: 740 nM), which reports on displacement of a structurally related, fluorescent chemical probe by candidate ligands.^15^ Encouraged by the significant benefit in biochemical and cellular potency, we co-crystallized MWAC-3075 with M^pro^ and found that the inhibitor binding conformation superimposes with MWAC-1871 (RMSD of 0.64 Å upon comparison of the two full co-crystal structures). In the co-structure of MWAC-3075 (**Figure 3B**, **Table S1, Figure S1**), the fluorine projects into the back pocket as expected and is readily accommodated without steric clashes, residing 3.6 Å from L27 (Cβ) and 4.3 Å from C145 (backbone N). Given the boost in potency and the benefit of blocking a potential site of metabolic activity, benzimidazole C-4 fluorination was carried forward in next generation analogues.

**Figure 3.**
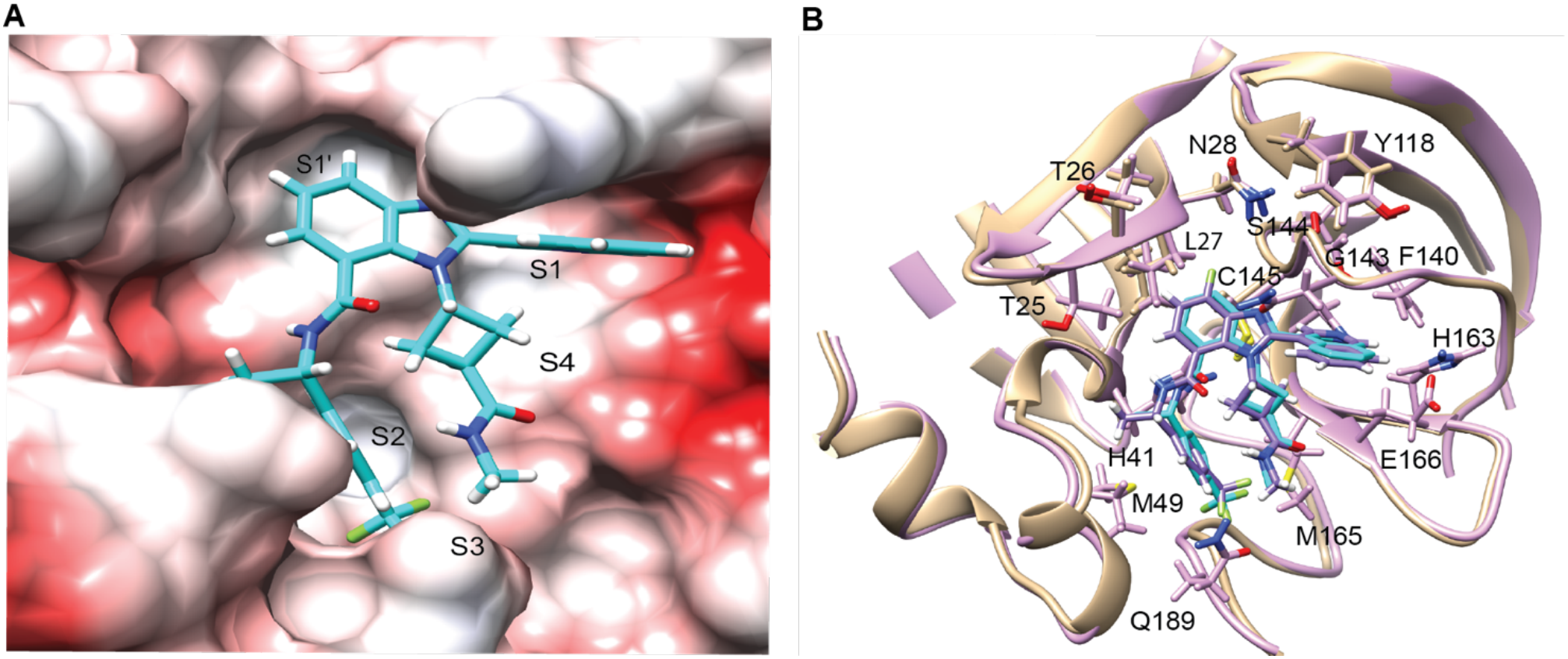
Active site architecture and comparative binding mode of MWAC-1871 (PDB: 38EH) and MWAC-3075 (PDB: 38EI) bound to SARS2 M^pro^. (A) Cutaway view of the M^pro^ active site, rendered as a solid molecular surface colored by lipophilicity (red: electronegative; white: neutral), in complex with MWAC-1871 in cyan, shown in stick representation. Substrate-binding subsites are labeled as S1′, S1, S2, S3, S4. The benzimidazole of MWAC-1871 occupies the S1′ subsite, packing into a well-defined cleft at the surface, while the backbone extends through S1, S2, and S4, and the vector for functionalization projects into the S3 pocket. (B) The MWAC-1871 complex is shown in pink/cyan and the MWAC-3075 complex in tan/purple. The C-4 fluorine of MWAC-3075 projects into a small back pocket formed by Leu27, Asn28, Tyr118, and Cys145. Selected active site residues are shown as sticks, and polar contacts and H-bonds are indicated by black dashed lines.

**Table 4.** Structure-Activity Relationships for 4-Benzimidazole (Back Pocket) Modifications^a^.

| **R** | **MWAC-** | **BDR (nM)** | **GoS (nM)** | **FP K<sub>D</sub> (nM)** |
|---|---|---|---|---|
| **H** | **1871** | 530 ± 50 | 920 ± 190 | 210 ± 22 |
| **D** | **3076** | 530 ± 65 | 750 ± 380 | 250 ± 2 |
| **F** | **3075** | 200 ± 35 | 96 ± 1.0 | 740 ± 140 |
| **Cl** | **2522** | 500 ± 15 | 810 ± 150 | >50000 |
| **CH<sub>3</sub>** | **2523** | >100000 | 19000 ± 1500 | >50000 |
| **CN** | **2747** | >25000 | 31000 ± 7500 | >50000 |
| **Br** | **2524** | 20000 ± 1500 | 6900 ± 950 | >50000 |

<sup>a</sup> BDR = Biochemical Dose Response assay; GoS = Gain of Signal cellular assay. FP K<sub>D</sub> = fluorescence polarization binding assay. Data are presented as mean ± SEM from at least 2 independent biological replicates, each done in at least technical duplicate.

### Modifications to the Terminus of the Southern Component of MWAC-1871

The carbonyl of the terminal amide on the southern moiety of MWAC-1871 engages in a H-bond with M^pro^ E166 (**Figure 2**). With this electrostatic interaction considered, we explored several terminal modifications that present oxygen to accept a H-bond but alter the terminal methylcarboxamide of MWAC-1871 (**Table 5**). Notably, we explored conversion of the terminal methylcarboxamide to a dimethylcarboxamide, MWAC-3065, with the hypothesis that removal of a H-bond donor may improve the propensity of MWAC-1871 for cellular efflux (Caco-2 efflux ratio, ER = 110). In general, all modifications were reasonably tolerated apart from MWAC-3080 that contains a shortened alkane and MWAC-3317 that terminates in a carboxylic acid. Sulfonamide-containing MWAC-3064 was less effective at inhibiting M^pro^ biochemical activity (BDR: 9100 nM) which may be attributable to sulfonamides being weaker H-bond-acceptors than amides,^16^ although cellular potency was largely retained (GoS: 1200 nM). We were particularly excited about the activity of dimethylcarboxamide MWAC-3082, as it was a potent inhibitor of M^pro^ in biochemical (BDR: 34 nM) and cellular (GoS: 430 nM) activity assays, while offering an improvement in the propensity of the chemotype for cellular efflux (EF: 14.6 *versus* 54.1 for monomethylcarboxamide MWAC-2941). Accordingly, the BCP-containing southern moiety with a terminal dimethylcarboxamide was prioritized in subsequent rounds of new analogue synthesis.

**Table 5.** Structure-Activity Relationships for Modifications to the Terminal (Southern) Methyl Amide^a^.

| **MWAC-** | **BDR (nM)** | **GoS (nM)** | **MWAC-** | **BDR (nM)** | **GoS (nM)** |
|---|---|---|---|---|---|
| **1871** | 530 ± 50 | 920 ± 190 | **3080** | 7100 ± 450 | 9400 ± 350 |
| **3065** | 7600 ± 400 | 1400 ± 470 | **3317** | 2100 ± 200 | 28000 ± 3700 |
| **2905** | 250 ± 30 | 6400 ± 500 | **2096** | 460 ± 100 | 1700 ± 50 |
| **3195** | 430 ± 10 | 1700 ± 310 | **3064** | 9100 ± 480 | 1200 ± 80 |
| **3081** | 130 ± 50 | 260 ± 7.5 | **3082** | 34 ± 9.0 | 430 ± 10 |

<sup>a</sup> BDR = Biochemical Dose Response assay; GoS = Gain of Signal cellular assay. Data are presented as mean ± SEM from at least 2 independent biological replicates, each done in at least technical duplicate.

### Addressing Metabolic Liabilities of MWAC-1871

Our preliminary SAR studies on MWAC-1871 yielded a series of favorable modifications on each part of the inhibitor that improved biochemical and/or cellular potency. Concurrently, we performed *in vitro* ADME profiling of MWAC-1871, which revealed cellular efflux and metabolic stability issues. MWAC-1871 is readily effluxed from Caco-2 cells (P_app_ A-B = 0.19 [10^-6^ cm/s]; P_app_ B-A = 20; ER = 110) and exhibits modest stability in human (Hm t_1/2_ = 35 min) and mouse (Mm t_1/2_ = 12 min) hepatic microsomes. Metabolite identification studies from treatment to mouse hepatic microsomes revealed hydroxylation on the southern cyclobutane and isoquinoline oxidation as the primary metabolites, with *N*-dealkylation of the eastern benzylic moiety being observed to a lesser extent (**Figure 4**). Given that aggressive isoquinoline replacements negatively impacted potency (**Table 3**) and that conversion of the southern moiety to a BCP ring system was favorable (*e.g.,* MWAC-3082, **Table 5**), we focused initially on addressing cellular efflux through the synthesis of several BCP-containing analogues (**Table 6**). MWAC-1871 has two unsatisfied H-bond donors (HBD), which are established predictors of cellular efflux.^17^ Conversion of the southern methylcarboxamide of MWAC-2941 to dimethylcarboxamide MWAC-3082 (one HBD) improved ER from 54 to 15. Motivated by these positive results and the propensity for *N*-dealkylation of the eastern moiety of MWAC-1871, we turned to amide isosteres that remove the NH HBD. Trifluoroethylamine is an established amide isostere.^18, 19^ Replacing the eastern amide with this moiety afforded MWAC-3619, which we separated to yield pure diastereomers (called MWAC-3619-001 and -002). As anticipated, both analogues exhibited substantially improved ER properties of 3.6 and 4.1, respectively, despite a significant loss of biochemical and cellular potency for both compounds (BDR: 43 and 1.1 µM; GoS: 21 and 1.3 µM). To balance the improvement of ER properties with M^pro^ inhibitory activity, MWAC-2988-001 and -002 were synthesized with the rationale that relaxing the structural rigidity of the southern moiety may permit an improvement in M^pro^ engagement and restore inhibitory potency. Disappointingly, MWAC-2988-001 was only weakly active, whereas MWAC-2988-002 was inactive in both BDR and GoS assays. Inverting the benzylic *S*-CH_3_ to *R*-CH_3_ (MWAC-3288-001 and -002) only resulted in a further loss of potency. Given the diminution of biochemical and cellular potency with the trifluoroethylamine amide isostere, we did not pursue the stereochemical assignment of each individual diastereomer and instead turned our attention to other approaches. To mitigate the H-bond donating capacity of the amide NH, we installed nitrogen at C-6 of the benzimidazole (MWAC-3943 and -4012) with the expectation that the H-bond accepting ability of the nitrogen may shield the HBD of the amide, thereby satisfying the HBD and mitigating cellular efflux. MWAC-3943 (BDR: 1100 nM; GoS: 3200 nM) and MWAC-4012 (BDR: 1800 nM; GoS: 1600 nM) were reasonably potent M^pro^ inhibitors with ER ratios of 2.5 and 2.8, respectively, but the loss of M^pro^ inhibitory potency was not tolerable. Taken together, although these designs yielded positive improvements in mitigating efflux, the loss in both biochemical and cellular potency required other strategies to tune the physicochemical properties of the chemotype.

**Figure 4.**
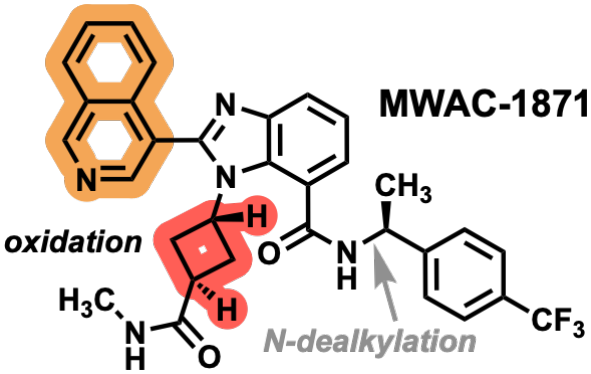
Metabolite profiling of MWAC-1871 in mouse hepatic microsomes (t_1/2_ = 12 min). Major metabolites were oxidation to the cyclobutene (red) and isoquinoline (orange). *N*-dealkylation of the eastern moiety was observed to a lesser degree. The site of dealkylation is denoted with the arrow.

**Table 6.** Correcting the Cellular Efflux Propensity of MWAC-1871^a^.

| **X** | **R** | **Y** | **Z** | **Isomer** | **R<sup>1</sup>** | **MWAC-** | **BDR (nM)** | **GoS (nM)** | **P<sub>app</sub> A-B** | **P<sub>app</sub> B-A** | **ER** |
|---|---|---|---|---|---|---|---|---|---|---|---|
|  | **CH<sub>3</sub>** | **CH** | **CH-CF<sub>3</sub> (dia1)** | ***S*** | **H** | **3619-001** | 43000 ± 7700 | 21000 ± 6400 | 0.71 | 2.6 | 3.6 |
|  | **CH<sub>3</sub>** | **CH** | **CH-CF<sub>3</sub> (dia2)** | ***S*** | **H** | **3619-002** | 1100 ± 190 | 1300 ± 450 | 0.79 | 3.2 | 4.1 |
|  | **H** | **CF** | **C=O** | ***S*** | **H** | **3122** | 13000 ± 99 | 3200 ± 1000 | 0.80 | 27 | 33 |
|  | **CH<sub>3</sub>** | **N** | **C=O** | ***S*** | **H** | **3943** | 1100 ± 110 | 3200 ± 820 | 6.1 | 16 | 2.5 |
|  | **CH<sub>3</sub>** | **N** | **C=O** | ***S*** | **F** | **4012** | 1800 ± 50 | 1600 ± 530 | 4.3 | 12 | 2.8 |
|  | **-** | **CH** | **CH-CF<sub>3</sub> (dia1)** | ***S*** | **H** | **2988-001** | 1700 ± 200 | 7100 ± 400 | ND | ND | ND |
|  | **-** | **CH** | **CH-CF<sub>3</sub> (dia2)** | ***S*** | **H** | **2988-002** | 100000 | 100000 | ND | ND | ND |
|  | **-** | **CH** | **CH-CF<sub>3</sub> (dia1)** | ***R*** | **H** | **3288-001** | 7600 ± 450 | 5100± 850 | 1.8 | 12 | 6.7 |
|  | **-** | **CH** | **CH-CF<sub>3</sub> (dia2)** | ***R*** | **H** | **3288-002** | >100000 | 100000 | 3.3 | 12 | 3.6 |

<sup>a</sup> BDR = Biochemical Dose Response assay; GoS = Gain of Signal cellular assay. Data are presented as mean ± SEM from at least 2 independent biological replicates, each done in at least technical duplicate. *P*<sub>app</sub> = Caco-2 Permeability Assays (10<sup>-6</sup> cm/s), A-B: apical to basolateral transport, B-A: basolateral to apical transport, ER: efflux ratio. ND: not determined, the Caco-2 assay was not performed.

### Functionalization of the Eastern Aromatic System Improves Potency

An examination of several small molecule inhibitor-M^pro^ co-crystal structures (by other research teams) revealed ligand halogenation at a position comparable to the eastern aromatic system on MWAC-1871.^20^ In addition, comparison of CDD-1819 with MWAC-1871 (**Figure 1**) in which the eastern naphthalene was truncated to a phenyl group, suggested that functionalization of the smaller aromatic ring could recover favorable M^pro^ contacts by occupying part of the volume vacated by the larger (naphthalene) ring. To lessen the conformational constraints of the southern moiety, we elected to use the alkane found in MWAC-2748 (**Table 3**) that exhibits favorable M^pro^ biochemical inhibition (BDR: 120 nM), but poor cellular activity, as the starting point. We designed four MWAC-2748 analogues bearing 3-fluoro, 3-chloro, 3-cyano and 3-methyl substituents and computationally evaluated the relative binding free energy (RBFE). Relative to MWAC-2748, the calculated ΔΔ*G* values were -0.75, -1.3, -1.2 and -0.61 kcal/mol, respectively, leading us to prioritize the chloro and cyano analogues for synthesis. 3-Chloro (MWAC-3290; BDR: 49 nM) and 3-cyano (MWAC-3707; BDR: 180 nM) analogues had improved biochemical inhibitory potency and both compounds possessed improved cellular activity compared to MWAC-2748 (**Table 7**). These experimental results are consistent with *in silico* modeling. Using BDR as an operational proxy for binding affinity, MWAC-3290 and MWAC-3707 exhibit experimental ΔΔ*G* values of -0.53 and -0.13 kcal/mol, respectively, relative to MWAC-2748, preserving the potency order predicted by free-energy perturbation (FEP) calculations. The halogenation modification characterized in these analogues was carried forward for next-generation compounds.

**Table 7.** Eastern Aromatic Ring Functionalization Improves Potency^a^.

| **R** | **MWAC-** | **BDR (nM)** | **GoS (nM)** | **FP K<sub>D</sub> (nM)** | **P<sub>app</sub> A-B** | **P<sub>app</sub> B-A** | **ER** |
|---|---|---|---|---|---|---|---|
| **H** | **2748** | 120 ± 11 | >100000 | ND | 0.24 | 22 | 91 |
| **Cl** | **3290** | 49 ± 2.0 | 150 ± 10 | 150 ± 78 | 0.18 | 23 | 130 |
| **CN** | **3707** | 96 ± 2.6 | 180 ± 76 | 80 ± 24 | 0.25 | 16 | 64 |

<sup>a</sup> BDR = Biochemical Dose Response assay; GoS = Gain of Signal cellular assay. FP K<sub>D</sub> represents fluorescence polarization binding assay. Data are presented as mean ± SEM from at least 2 independent biological replicates, each done in at least technical duplicate (ND, not determined). *P*<sub>app</sub> = Caco-2 Permeability Assays (10<sup>-6</sup> cm/s), A-B: apical to basolateral transport, B-A: basolateral to apical transport, ER: efflux ratio.

### Merging of Favorable Individual Structural Modifications

Several analogues from the initial SAR studies (*vide supra*) yielded improvements in biochemical and cellular M^pro^ inhibitory potency, as well as ADME properties. Conversion of the southern *trans*-cyclobutane to the BCP system (see MWAC-2941) and benzimidazole 4-fluorination (see MWAC-3075) improved M^pro^ inhibitory potency, and *N*,*N*-dimethylation of the southern amide (thereby removing a HBD) improved Caco-2 ER (see MWAC-3082). Combining these favorable modifications resulted in MWAC-3424, which exhibits excellent M^pro^ inhibitory potency in biochemical and cellular assays (BDR: 44 nM; GoS 110 nM), potency against SARS2 in cell culture (300 nM), and a modest benefit to efflux (ER: 60; **Table 8**). Given the improvements achieved with the chemotype, we next decided to pursue X-ray co-crystallization studies with MWAC-3424 to confirm its modality of protease binding.

**Table 8.** Combining Favorable Structural Modification from Prior SAR Efforts: Additional South Side Modifications and Tuning of Polarity^a^.

| **X** | **R<sup>1</sup>** | **R<sup>2</sup>** | **MWAC-** | **BDR (nM)** | **GoS (nM)** | **P<sub>app</sub> A-B** | **P<sub>app</sub> B-A** | **ER** | **Microsome Stability** |  |  |  |
|  |  |  |  |  |  |  |  |  | **t<sub>1/2</sub> (min)** |  | **IC** |  |
|  |  |  |  |  |  |  |  |  | **Hm** | **Mm** | **Hm** | **Mm** |
|---|---|---|---|---|---|---|---|---|---|---|---|---|
| **C=O** | **H** | **CH<sub>3</sub>** | **3427** | 860 ± 34 | 75 ± 1.0 | 0.52 | 27 | 51 | 12 | 3.7 | 57 | 190 |
| **C=O** | **H** | **CH<sub>3</sub>** | **3424** | 44 ± 5.0 | 110 ± 1.5 | 0.42 | 25 | 60 | 14 | 5.7 | 50 | 120 |
| **C=O** | **H** | **CH<sub>3</sub>** | **3817** | 16 ± 4.0 | 150 ± 20 | 0.47 | 17 | 37 | 42 | 7.3 | 17 | 95 |
| **C=O** | **H** | **CH<sub>3</sub>** | **3426** | 710 ± 10 | 720 ± 210 | 0.33 | 26 | 78 | 17 | 4.1 | 40 | 170 |
| **C=O** | **H** | **CH<sub>3</sub>** | **3815** | >100000 | >100000 | ND | ND | ND | 21 | 11 | 33 | 64 |
| **C=O** | **H** | **CH<sub>3</sub>** | **3816** | 7700 ± 400 | 11000 ± 100 | 1.3 | 12 | 9.2 | 18 | 6.1 | 40 | 110 |
| **C=O** | **H** | **CH<sub>3</sub>** | **3896** | >100000 | >100000 | ND | ND | ND | 10 | 5.8 | 68 | 120 |
| **C=O** | **CH<sub>3</sub>** | **CH<sub>3</sub>** | **4117** | 18000 ± 2000 | 5200 ±1600 | 3.1 | 19 | 6.3 | 6.6 | 4.9 | 210 | 280 |
| **CH<sub>2</sub>** | **H** | **CH<sub>3</sub>** | **3708** | 310 ± 10 | 470 ± 100 | 1.8 | 7.6 | 4.3 | 1.4 | 1.6 | 490 | 430 |
| **CH<sub>2</sub>** | **H** | **CF<sub>3</sub>** | **3709** | 3900 ± 100 | 4000 ± 1100 | ND | ND | ND | 2.5 | 2.5 | 280 | 280 |

<sup>a</sup> BDR = Biochemical Dose Response assay; GoS = Gain of Signal cellular assay. Data are presented as mean ± SEM from at least 2 independent biological replicates, each done in at least technical duplicate. *P*<sub>app</sub> = Caco-2 Permeability Assays (10<sup>-6</sup> cm/s), A-B: apical to basolateral transport, B-A: basolateral to apical transport, ER: efflux ratio. Microsome Stability = Compound Stability Assays performed with hepatic microsomal preparations (0.5 or 1.0 mg/mL microsomes), hm: human microsomes, Mm: mouse microsomes, IC: intrinsic clearance (µL/min/mg). ND: not determined.

X-ray co-crystallography of MWAC-3424 with M^pro^ (**Figure 5**, **Table S1**) showed the anticipated binding modality with several polar and hydrophobic interactions stabilizing the ligand to the protease active site. Notably, the isoquinoline nitrogen forms a H-bond with the side chain of H163, and the carbonyl oxygen adjacent to the BCP H-bonds with E166. The benzimidazole fluorine extends toward the S1′ region (and into the back pocket) as designed. Several other electrostatic and hydrophobic interactions contribute to ligand binding.

**Figure 5.**
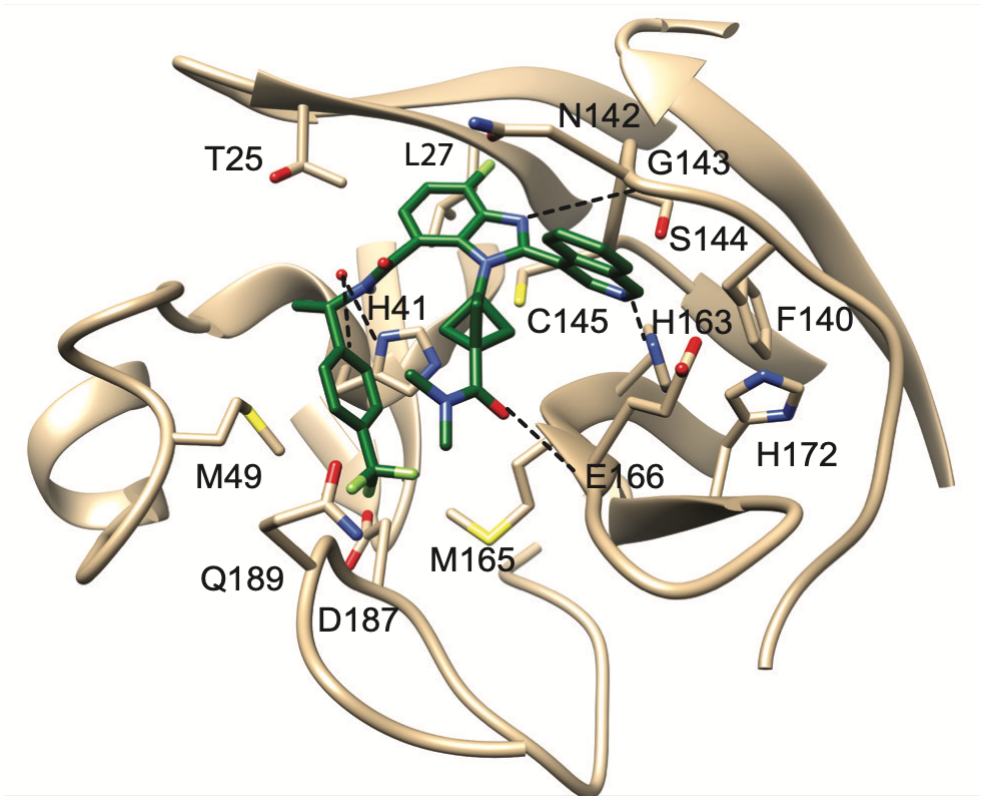
X-ray co-crystal structure of MWAC-3424 (PDB: 38JO) bound in the M^pro^ active site. M^pro^ is shown in tan and MWAC-3424 is shown in dark green. Selected active-site residues are shown as sticks; H-bonds and other polar contacts are indicated by black dashed lines.

MWAC-3424 was next advanced to ADME profiling. Studies of the inhibitor in human and mouse hepatic microsomes revealed only modest stabilities of 14 and 5.7 mins, respectively (**Table 8**). Metabolite identification studies of MWAC-3424 treated to mouse microsomes revealed three major products: (i) hydroxylation of the BCP ring, (ii) demethylation of the terminal *N*,*N*-dimethylcarboxamide, and to a lesser extent, (iii) *N*-dealkylation of the eastern benzylic system (**Figure 6**). Demethylation of the terminal dimethylcarboxamide yields MWAC-3817, which we synthesized and evaluated for M^pro^ inhibition. Gratifyingly, MWAC-3817 (x-ray co-structure shown in **Figure S2**, **Table S1**) is equipotent to MWAC-3424 in biochemical and cellular M^pro^ inhibition assays (BDR: 16 nM; GoS 150 nM) and has slightly improved stability in hepatic microsomes (t_1/2_ = 42 min Hm and 7.3 min Mm) versus its congener. Given these data, we conclude that incorporation of a dimethylamide to the inhibitor terminus (to lower cellular efflux by removing a HBD) should be retained in future analogues with the knowledge that metabolic *N*-demethylation likely confers an equipotent M^pro^ inhibitor. We next examined if homologation of the terminal dimethylcarboxamide to the BCP ring by one methylene could improve potency and/or metabolic stability. Unfortunately, MWAC-3426 was substantially less potent than MWAC-3424 (BDR & GoS: > 700 nM). Efforts to improve the ER properties of MWAC-3424 by modifying the (eastern) benzimidazole amide through amide (NH) methylation (MWAC-4117) or removal of the amide carbonyl (MWAC-3708 and -3709) was unsuccessful, as both hepatic microsomal stability and M^pro^ inhibitory potency were decreased.

**Figure 6.**
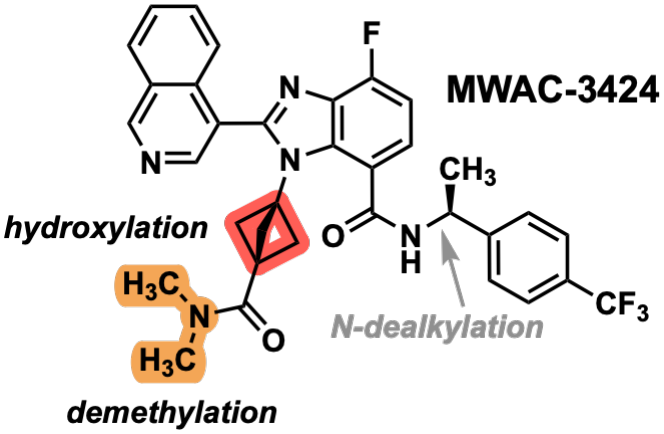
Metabolite profiling of MWAC-3424 in mouse hepatic microsomes (t_1/2_ = 5.7 min). Major metabolites were oxidation to the BCP (red) and *N*-demethylation (orange). *N*-dealkylation of the eastern moiety was observed to a lesser degree. The site of dealkylation is denoted with the arrow.

Given the lipophilicity of MWAC-3424 (LogD = 4.0) and that BCP hydroxylation is a major metabolite (**Figure 6**), we rationalized the oxygenation of the southern BCP ring system may improve metabolic stability by lowering the lipophilicity of the inhibitor. Accordingly, MWAC-3815, -3816, and -3896 were synthesized and evaluated for M^pro^ inhibitory potency and stability in hepatic microsomes (**Table 8**). Unfortunately, these analogues resulted in either a substantial reduction or complete loss of M^pro^ inhibitory potency and negligible benefits to metabolic stability. Taken together, we elected to proceed with non-modified BCP rings in future generation compounds.

### Revisiting the Western Isoquinoline to Optimize Metabolic Stability

Given the propensity for MWAC-3424 to be oxidized on the western isoquinoline, we investigated if halogenation (*e.g.,* fluorination or chlorination) could block the unidentified site of hydroxylation (**Table 9**). Accordingly, MWAC-3710 to -3714, and -3620 were synthesized and evaluated for M^pro^ inhibition biochemically and in cell culture. Fluorination at the 6- (MWAC-3620) and 7-positions (MWAC-3712) (x-ray co-structures provided in **Figure S3**, **Table S1**) were well-tolerated with biochemical and cellular potencies nearly identical to MWAC-3424 (MWAC-3620: BDR: 46 nM, GoS: 100 nM and MWAC-3712: BDR: 54 nM, GoS: 130 nM) and murine metabolic stability was improved 3-fold with MWAC-3712 (t_1/2_ = 15 min *versus* 5.7 min for MWAC-3424). Several other modifications were similarly explored, such as hydroxymethylation (MWAC-3614), hydroxylation (MWAC-3622), and conversion of the isoquinoline to phthalazine (MWAC-3944) or tetrahydroisoquinoline (MWAC-3615); unfortunately, each modification was highly disfavored for M^pro^ binding (FP K_D_ > 50 μM). Interestingly, we screened several pyrrolopyridines (including MWAC-3897 that yielded an x-ray co-structure; **Figure S4**, **Table S2**) and found that *N*-methyl analogue MWAC-3946 exhibited favorable biochemical (BDR: 47 nM) and cellular (GoS: 120 nM) M^pro^ inhibition, as well as binding affinity (FP K_D_: 0.5 nM). Unfortunately, HLM and MLM stability (t_1/2_ = 14 min Hm and 12 min Mm) was not substantially improved in comparison to MWAC-3424. Given these results, we elected to retain the 7-fluoroisoquinoline modification in subsequent analogues.

**Table 9.** Addressing Isoquinoline (West Side) Metabolism on MWAC-3424^a^.

| **MWAC-** | **BDR (nM)** | **GoS (nM)** | **FP K<sub>D</sub> (nM)** | **P<sub>app</sub> A-B** | **P<sub>app</sub> B-A** | **ER** | **Microsome Stability** |  |  |  |
|  |  |  |  |  |  |  | **t<sub>1/2</sub> (min)** |  | **IC** |  |
|  |  |  |  |  |  |  | **Hm** | **Mm** | **Hm** | **Mm** |
|---|---|---|---|---|---|---|---|---|---|---|
| **3711** | 600 ± 350 | 960 ± 90 | 57 ± 36 | 1.2 | 11 | 8.8 | 15 | 5.6 | 47 | 120 |
| **3713** | 280 ± 91 | 750 ± 90 | 10 ± 1.0 | 1.7 | 15 | 8.7 | 16 | 12 | 43 | 56 |
| **3712** | 54 ± 4.2 | 130 ± 20 | 3.0 ± 0.5 | 0.89 | 17 | 19 | 14 | 15 | 50 | 46 |
| **3620** | 46 ± 6.2 | 100 ± 22 | 4.0 ± 0.2 | 0.39 | 22 | 55 | 9.7 | 5.3 | 72 | 130 |
| **3714** | 67 ± 14 | 490 ± 30 | 2.0 ± 0.9 | 0.97 | 20 | 21 | 14 | 5.4 | 50 | 130 |
| **3710** | 6500 ± 890 | >100000 | >10000 | ND | ND | ND | 19 | 10 | 37 | 67 |
| **3614** | 83 ± 8.9 | 32 ± 6.5 | 5.5 ± 1.5 | 0.23 | 26 | 110 | 8.8 | 13 | 79 | 54 |
| **3622** | >100000 | >100000 | >100000 | 0.03 | 11 | 390 | 59 | >120 | 12 | < 6 |
| **3944** | 780 ± 190 | >100000 | >50000 | ND | ND | ND | 96 | 38 | 7 | 18 |
| **3615** | 5800 ± 220 | 800 ± 210 | >25000 | 0.46 | 30 | 65 | 5.9 | 6.6 | 120 | 110 |
| **3428** | 390 ± 30 | 2000 ± 200 | 0.3 ± 0.1 | ND | ND | ND | 85 | 39 | 8 | 18 |
| **3897** | 130 ± 9.0 | 620 ± 140 | 10 ± 2.0 | 0.38 | 16 | 43 | 10 | 16 | 67 | 43 |
| **4187** | 420 ± 13 | 21000 ± 3100 | >10000 | ND | ND | ND | >120 | >120 | <12 | <12 |
| **3946** | 47 ± 7.0 | 120 ± 37 | 0.5 ± 0.1 | 0.39 | 15 | 37 | 14 | 12 | 50 | 60 |
| **3616** | 110 ± 23 | 300 ± 15 | 44 ± 4.0 | 0.14 | 26 | 190 | ND | ND | ND | ND |
| **3617** | 6900 ± 800 | 3100 ± 850 | >50000 | 0.25 | 28 | 110 | ND | ND | ND | ND |
| **3618** | >100000 | >100000 | >100000 | 0.06 | 17 | 300 | ND | ND | ND | ND |

<sup>a</sup> BDR = Biochemical Dose Response assay; GoS = Gain of Signal cellular assay. FP K<sub>D</sub> represents fluorescence polarization binding assay. Data are presented as mean ± SEM from at least 2 independent biological replicates, each done in at least technical duplicate. *P*<sub>app</sub> = Caco-2 Permeability Assays (10<sup>-6</sup> cm/s), A-B: apical to basolateral transport, B-A: basolateral to apical transport, ER: efflux ratio. Microsome Stability = Compound Stability Assays performed with hepatic microsomal preparations (1.0 mg/mL microsomes), Hm: human microsomes, Mm: mouse microsomes, IC: intrinsic clearance (µL/min/mg). ND: not determined.

### MWAC-4188 is the Lead M^pro^ Inhibitor

Conversion of the trifluoromethyl benzene in MWAC-3814 (x-ray co-structure shown in **Figure S5**, **Table S2**) to difluoromethoxy benzene (resulting in MWAC-3895) was favored since the modification was neutral with respect to biochemical (BDR: 11 *versus* 24 nM) and cellular M^pro^ inhibition (GoS: 73 *versus* 25 nM; **Table 10**), but reduced lipophilicity (LogD = 4.1 for MWAC-3814 *versus* 3.5 for MWAC-3895), which we hypothesized could benefit cellular efflux and hepatic metabolism issues. Most new analogues contained the difluoromethoxy substituent. In addition, we acquired new data further supporting our conclusion that *N*-demethylation products are equipotent to their dimethylcarboxamide congeners (see MWAC-3895 and MWAC-4011) (x-ray co-structures shown in **Figure S5**, **Table S2**). Our previous halogen scan of the western isoquinoline revealed that 5-, 6-, and 7-fluoroisoquinolines (**Table 9**) were nearly equivalent with respect to enhancing M^pro^ inhibitory potency. Therefore, we incorporated each of these modifications into new analogues (**Table 10**). Fluorinated isoquinolines MWAC-4113 to -4115, which also bear fluorine adjacent to the eastern difluoromethoxy group (based on computational results; **Table 7**), were similarly potent (BDR: 14-62 nM; GoS: 45-170 nM; FP K_D_: 8-43 nM: SARS2 virus: 840-2400 nM). We next synthesized a second set of compounds, but with chlorine adjacent to the eastern difluoromethoxy group, resulting in MWAC-4188 to -4190. Profiling of these analogues revealed (slightly) enhanced M^pro^ inhibition (BDR: 23-34 nM; GoS: 23-110 nM; FP K_D_: 8-130 nM: SARS2 virus: 120-980 nM). We were particularly excited about MWAC-4188, which was found to have the most potent cellular M^pro^ inhibitory activity (GoS: 23 nM) and cellular antiviral activity (120 nM) among the series (**Table 10**). In uninfected Vero-E6-AT cells, none of the analogues in this series was cytotoxic at concentrations relevant to antiviral activity (CC_50_: 45 µM to >100 µM), yielding selectivity indexes (SI; CC_50_/antiviral EC_50_) of 21 to >830 (**Table 10**). MWAC-4188 showed no measurable cytotoxicity at the highest concentration tested (CC_50_ >100 µM), and it had the highest selectivity in the series (SI > 830). Moreover, MWAC-4188 offered the highest stability in mouse hepatic microsomes (t_1/2_: 26 min) despite the increase in lipophilicity resulting from the additional chlorine (LogD: 4.1) that also affected (negatively) kinetic solubility (12 μM; **Table 11**). However, on balance, we speculate that the increased lipophilicity of MWAC-4188 enhances its plasma protein binding property (99.8%), thereby protecting it from rapid metabolic inactivation. Taken together based on the data shown in **Tables 10** and **11**, we nominated MWAC-4188 as our advanced lead M^pro^ inhibitor and moved it forward to structural studies with the protease, as well as PK profiling in mice.

**Table 10.** M^pro^ Inhibitory Potency, Binding Affinity, and Antiviral Activity of Analogues Containing Favorable Modifications^a^.

| **R** | **R<sup>1</sup>** | **R<sup>2</sup>** | **R<sup>3</sup>** | **R<sup>4</sup>** | **R<sup>5</sup>** | **R<sup>6</sup>** | **MWAC-** | **BDR (nM)** | **GoS (nM)** | **FP K<sub>D</sub> (nM)** | **Antiviral (nM)** | **CC<sub>50</sub> (nM)** | **SI** |
|---|---|---|---|---|---|---|---|---|---|---|---|---|---|
| **CH<sub>3</sub>** | **CF<sub>3</sub>** | **F** | **H** | **H** | **H** | **H** | **3814** | 11 ± 4.2 | 73 ± 10 | 2.0 ± 0.3 | 410 ± 86 | 66000 | 160 |
| **CH<sub>3</sub>** | **OCHF<sub>2</sub>** | **H** | **H** | **H** | **H** | **H** | **3425** | 44 ± 8.5 | 110 ± 26 | 10 ± 2.0 | 510 ± 7.0 | >100000 | >200 |
| **CH<sub>3</sub>** | **OCHF<sub>2</sub>** | **F** | **H** | **H** | **H** | **H** | **3895** | 24 ± 4.2 | 25 ± 8.0 | 9.0 ± 2.0 | 780 ± 180 | >100000 | >130 |
| **H** | **OCHF<sub>2</sub>** | **F** | **H** | **H** | **H** | **H** | **4011** | 18 ± 3.9 | 51 ± 18 | 4.0 ± 1.0 | 690 ± 220 | >100000 | >150 |
| **CH<sub>3</sub>** | **OCHF<sub>2</sub>** | **Cl** | **H** | **H** | **H** | **H** | **3894** | 14 ± 4.4 | 29 ± 7.3 | 2.0 ± 0.5 | 290 ± 46 | 77000 | 270 |
| **CH<sub>3</sub>** | **CF<sub>3</sub>** | **F** | **H** | **H** | **H** | **H** | **3898** | 18 ± 2.3 | 47 ± 10 | 8.0 ± 4.0 | 4000 ± 260 | 84000 | 21 |
| **CH<sub>3</sub>** | **CF<sub>3</sub>** | **H** | **CH<sub>3</sub>** | **H** | **H** | **H** | **3945** | 37 ± 13 | 120 ± 35 | 19 ± 1.0 | 91 ± 22 | 45000 | 500 |
| **CH<sub>3</sub>** | **OCHF<sub>2</sub>** | **F** | **H** | **F** | **H** | **H** | **4113** | 50 ± 10 | 60 ± 18 | 43 ± 7.0 | 980 ± 140 | >100000 | >100 |
| **CH<sub>3</sub>** | **OCHF<sub>2</sub>** | **F** | **H** | **H** | **F** | **H** | **4114** | 14 ± 4.0 | 45 ± 14 | 8.0 ± 0.6 | 840 ± 230 | 96000 | 110 |
| **CH<sub>3</sub>** | **OCHF<sub>2</sub>** | **F** | **H** | **H** | **H** | **F** | **4115** | 62 ± 15 | 170 ± 53 | 25 ± 3.0 | 2400 ± 170 | >100000 | >42 |
| **CH<sub>3</sub>** | **OCHF<sub>2</sub>** | **Cl** | **H** | **F** | **H** | **H** | **4188** | 27 ± 2.5 | 23 ± 5.0 | 8.0 ± 0.2 | 120 ± 24 | >100000 | >830 |
| **CH<sub>3</sub>** | **OCHF<sub>2</sub>** | **Cl** | **H** | **H** | **F** | **H** | **4189** | 23 ± 2.6 | 28 ± 8.2 | 8.0 ± 2.0 | 800 ± 140 | >100000 | >130 |
| **CH<sub>3</sub>** | **OCHF<sub>2</sub>** | **Cl** | **H** | **H** | **H** | **F** | **4190** | 34 ± 8.2 | 110 ± 11 | 130 ± 21 | 980 ± 90 | >100000 | >100 |

<sup>a</sup> BDR = Biochemical Dose Response assay; GoS = Gain of Signal cellular assay. FP K<sub>D</sub> represents fluorescence polarization binding assay. Antiviral = Recombinant attenuated raSARS2-M<sup>pro</sup>-H132 infection induced cytopathic effect assay. CC<sub>50</sub> = the 50% cytotoxic concentration, the compound concentration that reduces cell viability by 50% relative to vehicle-treated control cells. SI = selectivity index, CC<sub>50</sub>/Antiviral EC<sub>50</sub>. Data are presented as mean ± SEM from at least 2 independent biological replicates, each done in at least technical duplicate.

**Table 11.** Cellular Permeability and Metabolic Stability in Hepatic Microsomes of Analogues Containing Favorable Modifications^a^.

| **R** | **R<sup>1</sup>** | **R<sup>2</sup>** | **R<sup>3</sup>** | **R<sup>4</sup>** | **R<sup>5</sup>** | **R<sup>6</sup>** | **MWAC-** | **LogD** | **KS (µM)** | **PPB (%)** | **P<sub>app</sub> A-B** | **P<sub>app</sub> B-A** | **ER** | **Microsome Stability** |  |  |  |
|  |  |  |  |  |  |  |  |  |  |  |  |  |  | **t<sub>1/2</sub> (min)** |  | **IC** |  |
|  |  |  |  |  |  |  |  |  |  |  |  |  |  | **Hm** | **Mm** | **Hm** | **Mm** |
|---|---|---|---|---|---|---|---|---|---|---|---|---|---|---|---|---|---|
| **CH<sub>3</sub>** | **CF<sub>3</sub>** | **F** | **H** | **H** | **H** | **H** | **3814** | 4.1 | 22 | 99.6 | 1.0 | 14 | 14 | 9.7 | 6.8 | 72 | 100 |
| **CH<sub>3</sub>** | **OCHF<sub>2</sub>** | **H** | **H** | **H** | **H** | **H** | **3425** | ND | ND | ND | 0.29 | 27 | 93 | 19 | 5.4 | 36 | 130 |
| **CH<sub>3</sub>** | **OCHF<sub>2</sub>** | **F** | **H** | **H** | **H** | **H** | **3895** | 3.5 | 66 | 99.6 | 0.98 | 17 | 17 | 9.1 | 4.4 | 76 | 160 |
| **H** | **OCHF<sub>2</sub>** | **F** | **H** | **H** | **H** | **H** | **4011** | 3.5 | 140 | 99.7 | 0.26 | 11 | 43 | ND | ND | ND | ND |
| **CH<sub>3</sub>** | **OCHF<sub>2</sub>** | **Cl** | **H** | **H** | **H** | **H** | **3894** | 4.0 | 19 | 99.7 | 1.1 | 14 | 13 | 4.5 | 4.0 | 150 | 180 |
| **CH<sub>3</sub>** | **CF<sub>3</sub>** | **F** | **H** | **H** | **H** | **H** | **3898** | 3.9 | 78 | 99.7 | 0.36 | 14 | 40 | 32 | 10 | 22 | 67 |
| **CH<sub>3</sub>** | **OCHF<sub>2</sub>** | **F** | **H** | **F** | **H** | **H** | **4113** | 3.7 | 44 | 99.7 | 0.37 | 28 | 75 | 15 | 20 | 90 | 70 |
| **CH<sub>3</sub>** | **OCHF<sub>2</sub>** | **F** | **H** | **H** | **F** | **H** | **4114** | 3.7 | 47 | 99.8 | 0.40 | 29 | 73 | 9.8 | 6.0 | 140 | 230 |
| **CH<sub>3</sub>** | **OCHF<sub>2</sub>** | **F** | **H** | **H** | **H** | **F** | **4115** | 3.4 | 69 | 99.4 | 0.31 | 28 | 89 | 22 | 13 | 63 | 100 |
| **CH<sub>3</sub>** | **OCHF<sub>2</sub>** | **Cl** | **H** | **F** | **H** | **H** | **4188** | 4.1 | 12 | 99.8 | 0.50 | 25 | 50 | 15 | 26 | 94 | 53 |
| **CH<sub>3</sub>** | **OCHF<sub>2</sub>** | **Cl** | **H** | **H** | **F** | **H** | **4189** | 4.0 | 24 | 99.7 | 0.36 | 22 | 65 | 8.0 | 5.0 | 170 | 280 |
| **CH<sub>3</sub>** | **OCHF<sub>2</sub>** | **Cl** | **H** | **H** | **H** | **F** | **4190** | 3.7 | 19 | 99.6 | 0.33 | 22 | 68 | 13 | 13 | 110 | 100 |

<sup>a</sup> LogD = LogD<sub>7.4</sub> measured in 1-octanol/PBS. KS = Kinetic Solubility in PBS buffer at pH 7.4. PPB = Plasma Protein Binding in human plasma. *P*<sub>app</sub> = Caco-2 Permeability Assays (10<sup>-6</sup> cm/s), A-B: apical to basolateral transport, B-A: basolateral to apical transport, ER: efflux ratio. Microsome Stability = Compound Stability Assays performed with hepatic microsomal preparations (0.5-1.0 mg/mL microsomes), Hm: human microsomes, Mm: mouse microsomes, IC: intrinsic clearance (µL/min/mg). ND: not determined.

The X-ray co-crystal structures of the three constitutional isomers, MWAC-4188, -4189, and -4190, revealed conserved active site binding to the protease (**Figure 7**; **Table S3**) that is similar to MWAC-3894, which lacks fluorine on the isoquinoline (**Figure S5**, **Table S2**). Across all structures, the isoquinoline nitrogen H-bonds to the H163 sidechain and is positioned near S144. The benzimidazole nitrogen makes a close polar contact with the backbone NH of G143 and lies about 3.2 Å from the C145 sidechain. The ligand carbonyl oxygen also interacts with the backbone NH of E166 (as seen in other structures; **Figures 3** and **5**). These conserved contacts anchor the scaffold within the S1 pocket and oxyanion-hole region. In the S2 pocket, the compounds maintain hydrophobic contacts with the side chains of H41, M49, and M165. The conserved chlorine substituent is positioned approximately 3.3 Å from the H41 side chain and occupies a similar position in all three structures. The main structural difference among the three isomers is the orientation of the variable fluorine substituent in the S1 pocket. In MWAC-4188, the isoquinoline fluorine points toward the E166 side chain, but remains 4.3 Å from the carboxylate oxygen, suggesting little direct interaction. In MWAC-4189, the isoquinoline fluorine is directed toward the N142 side chain, but this interaction (with fluorine) is more direct in MWAC-4190. Thus, moving the fluorine around the ring changes the local fit against N142 while leaving the major polar and hydrophobic interactions of the scaffold largely unchanged. The three isomers are highly similar overall with a Cα RMSD of 0.26 Å, confirming that the M^pro^ adopts an essentially identical conformation regardless of the fluorine substitution.

**Figure 7.**
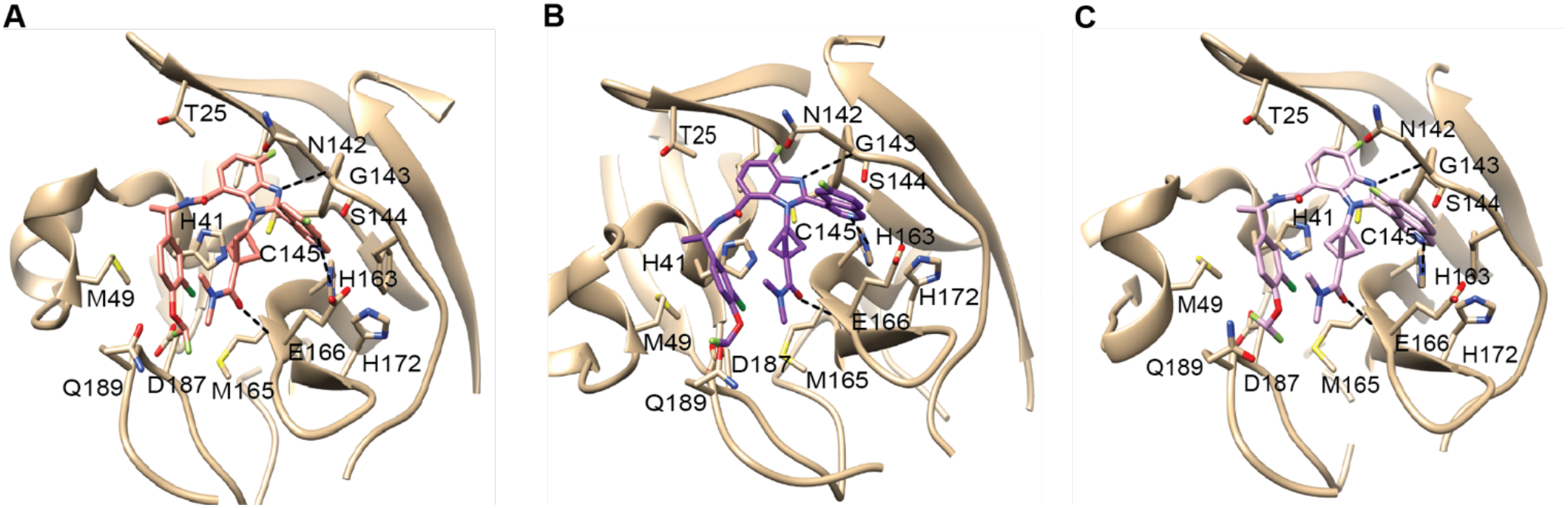
X-ray co-crystal structures of (A) MWAC-4188 (PDB: 38IC), (B) MWAC-4189 (PDB: 38ID), and (C) MWAC-4190 (PDB: 38IE) bound within the M^pro^ active site. M^pro^ is shown in tan and selected active-site residues are shown as sticks. MWAC-4188, MWAC-4189, and MWAC-4190 are shown as salmon, purple, and light-pink sticks, respectively. Selected H-bonding and polar interactions are indicated by black dashed lines.

We next benchmarked MWAC-4188 to the clinically approved M^pro^ inhibitors for antiviral potency in cell culture. Nirmatrelvir inhibits SARS2 infection as a single agent (EC_50_: 490 nM) and this activity is improved substantially by co-dosing with the CYP3A4 and P-glycoprotein (P-gp) efflux inhibitor ritonavir (EC_50_: 51 nM),^4, 5^ an almost 10-fold improvement in potency (**Figure 8**). The potency of ensitrelvir is only minimally affected by ritonavir co-treatment (EC_50_: 49 nM – ritonavir; EC_50_: 39 nM + ritonavir). As a single agent, MWAC-4188 (EC_50_: 120 nM) is 4-fold more potent than nirmatrelvir and only 2.4-fold less potent than ensitrelvir for inhibiting SARS2 infection. Co-dosing of MWAC-4188 with ritonavir yields a 5-fold improvement in potency (EC_50_: 23 nM) and results in an antiviral potency similar to clinically approved therapies (nirmatrelvir + ritonavir = Paxlovid; ensitrelvir = Xocova). Given the promising potency of MWAC-4188 we next moved to *in vivo* PK profiling.

**Figure 8:**
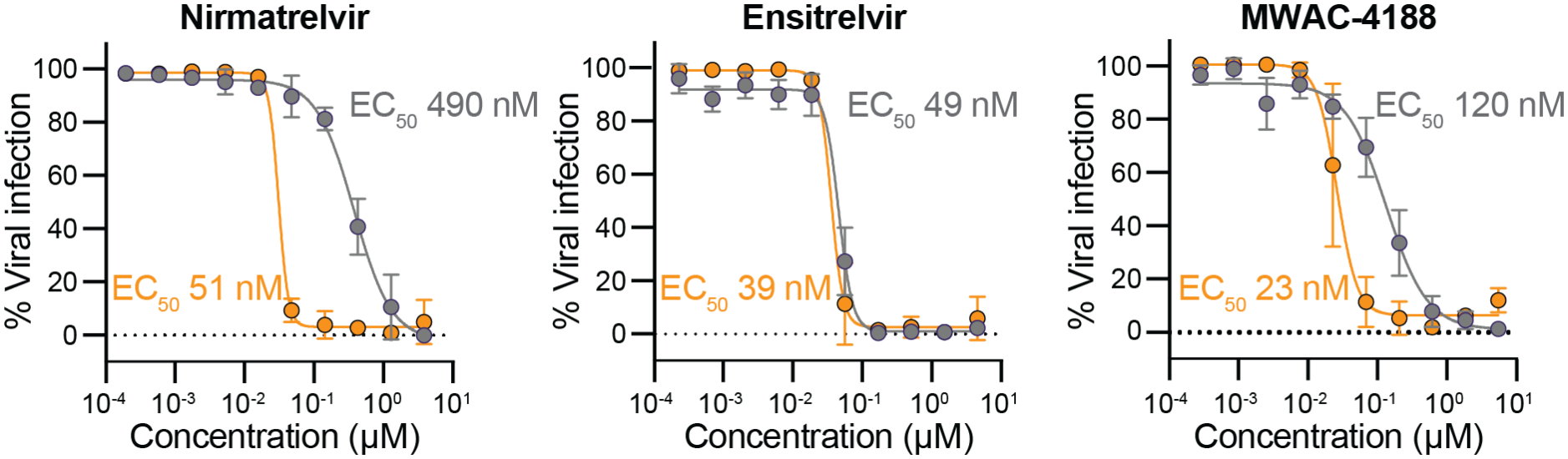
Antiviral activity of nirmatrelvir, ensitrelvir, and MWAC-4188. Recombinant attenuated raSARS2-M^pro^-H132 infectivity in Vero-E6-AT cells in the presence of the indicated concentrations of nirmatrelvir, ensitrelvir, or MWAC-4188 with (orange) or without (gray) 10 µM ritonavir. Data are plotted as mean ± range from two biologically independent experiments (several range bars are smaller than the data points).

MWAC-4188, -4189, and -4190 were each evaluated for PK properties in healthy CD-1 mice. Oral administration of each compound revealed relatively short half-lives (*T*_1/2_: 0.75-1.4 h) with MWAC-4188 having the slowest rate to achieve *C*_max_ (*T*_max_: 0.50 h; **Table 12**), which may be attributable to its slightly higher plasma protein binding properties (human PPB: 99.8%, **Table 11**). Maximum achievable concentrations for each compound with p.o. dosing (*C*_max_: 4.1-4.4 μM) were above IC_50_/EC_50_ requirements for antiviral potency (albeit with short *T*_1/2_) with MWAC-4188 offering longer duration of coverage (at 2 hr: mean 830 ng/mL in plasma *versus* 15 and 100 ng/mL mean compound for MWAC-4189 and -4190, respectively). IV administration revealed similar short half-lives with MWAC-4188 achieving a substantially higher oral bioavailability (%F: 58; V_z_/F = 4.4 L/kg) versus MWAC-4189 and -4190 (%F: 26, both compounds; V_z_/F = 24 L/kg, MWAC-4189; V_z_/F = 10 L/kg, MWAC-4190). Taken together, MWAC-4188 was advanced into efficacy studies in mice due to its potent antiviral activity (**Table 10** and **Figure 8**), best-in-series metabolic stability (**Table 11**), and 2-fold higher oral bioavailability versus structurally similar analogues with near-equivalent potencies (**Table 12**).

**Table 12.**
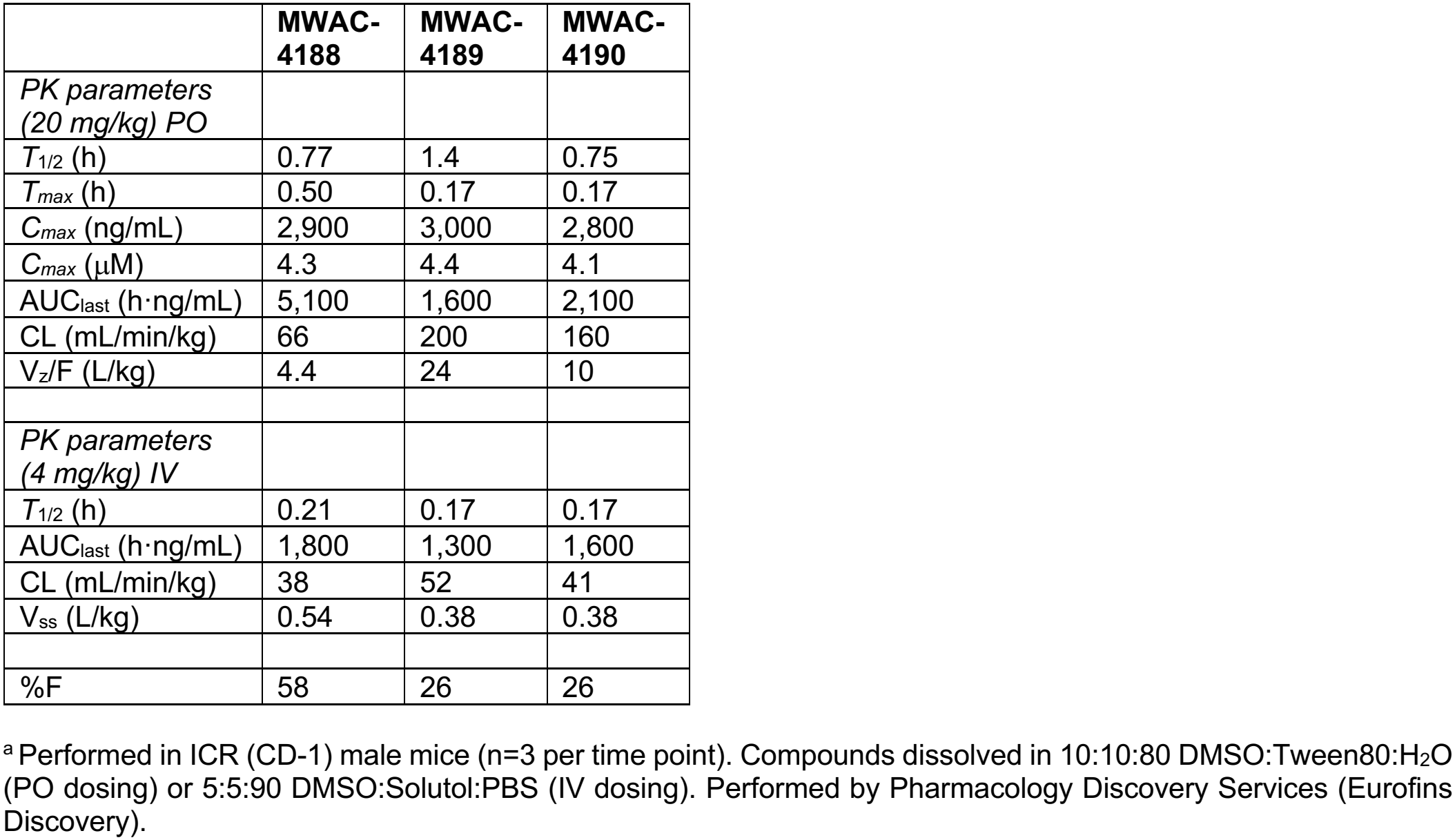
Pharmacokinetics profiling of MWAC-4188, -4189, and -4190 in mice^a^.

Finally, we performed a pilot antiviral efficacy study with MWAC-4188 in SARS2-infected mice to gauge if this novel inhibitor reduces virus loads *in vivo*. We benchmarked MWAC-4188 to clinically used drugs nirmatrelvir (without ritonavir boosting) and ensitrelvir. MWAC-4188, nirmatrelvir, and ensitrelvir were dosed p.o. (25 mg/kg) daily to SARS2 Omicron XBB.1.5 variant (hCoV-19/USA/MD-HP40900/2022) infected C57BL/6 mice. At 2 days post-infection (dpi), a 36-fold (1.6 log_10_) reduction in SARS2 viral titer was measured in the lungs of mice treated with MWAC-4188 compared to vehicle-treated mice, which is comparable (5.9-fold reduction) to the effect of nirmatrelvir (**Figure 9**, left). Ensitrelvir yielded the largest fold-reduction a 2 dpi (**Figure 9**, left), which is anticipated because, unlike MWAC-4188 and nirmatrelvir, it does not have significant metabolic or efflux issues. At a later time-point (5 dpi), however, no significant differences were found among experimental groups, which is likely due to viral clearance mediated by host immune system (**Figure 9**, right). We hypothesize that MWAC-4188, like nirmatrelvir, would benefit from co-dosing with ritonavir, thereby improving exposure to the inhibitor and enhancing its antiviral efficacy. It is also likely that higher concentrations, increased dosing frequencies, or different dosing modalities could increase MWAC-4188 exposure and antiviral potency. Notwithstanding, this pilot study met the requirement of demonstrating that MWAC-4188 is an orally bioavailable antiviral agent that can reduce infectious SARS2 in mice.

**Figure 9:**
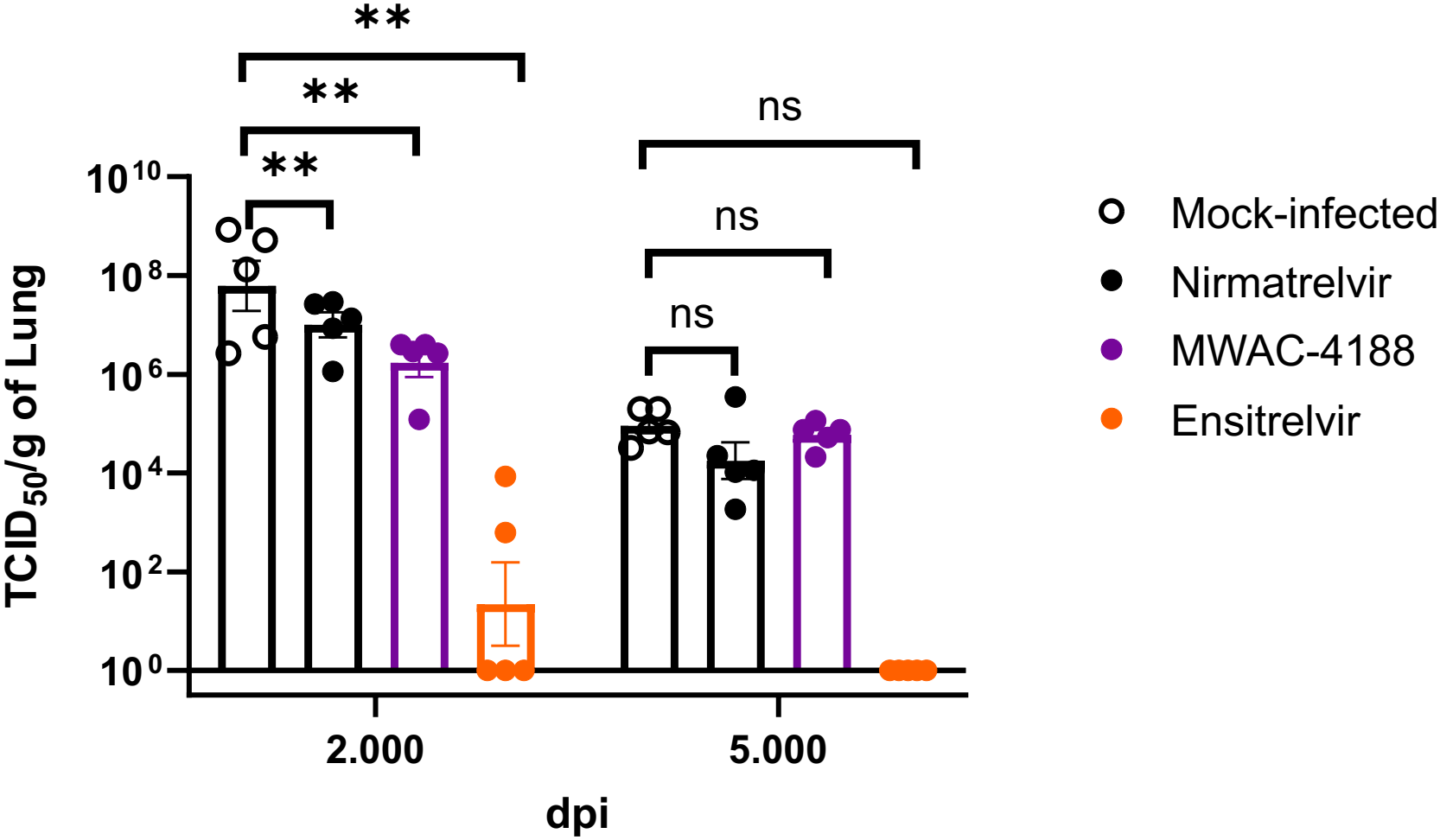
*In vivo* antiviral activity of nirmatrelvir, ensitrelvir, and MWAC-4188. 8- to 10-week-old female C57BL/6 mice were inoculated intranasally with 1 × 10^4^ PFU of SARS2 Omicron XBB.1.5 variant. From days -1 to 4 post infection, mice were administered orally (p.o.) with 25 mg/kg of either nirmatrelvir, ensitrelvir, MWAC-4188, or PBS, once daily. Lung tissues were collected on days two and five post infection (dpi, days post infection) for viral load quantification by TCID_50_ assays. Data are presented as mean ± S.E.M. from n = 5 animals per condition. Lung viral load is represented in log_10_-scale and assessed for statistical significance using an ordinary two-way ANOVA, followed by a Dunnett’s multiple comparisons test (** p < 0.01 and n.s. p > 0.99).

## Conclusions

Our team previously identified the benzimidazole SARS2 M^pro^ inhibitor, MWAC-1871, from a DNA-encoded library screen.^11^ Hit-to-lead optimization studies in the current work improved upon several features of this initial compound through systematic modifications to the southern, eastern, and western regions of the molecule, as well as select modifications to the core benzimidazole arriving at MWAC-4188, which has improved biochemical (BDR: 27 nM, 20-fold) and cellular (GoS: 23 nM, 40-fold) M^pro^ inhibitory potency compared to MWAC-1871. Moreover, MWAC-4188 achieves nanomolar SARS2 inhibitory activity in cell culture (EC_50_ = 120 nM), which is comparable to that of the clinically approved M^pro^ inhibitors, nirmatrelvir and ensitrelvir. Our studies to optimize inhibitor potency and physicochemical and ADME/PK properties were facilitated by 14 X-ray co-crystal structures of ligands bound to M^pro^ that defined essential H-bonding, hydrophobic, and other electrostatic interactions that contribute to binding. ADME/PK profiling revealed that advanced analogues in the chemotype are hydrophobic (LogD ∼ 4), which likely contributes to their short hepatic microsomal half-lives. Efforts to reduce hydrophobicity without negatively affecting potency were minimally successful. However, on balance, the high plasma protein binding features of advanced compounds (PPB: 99.5+%) may benefit compound stability to enable PK properties that are suitable for efficacy studies. *In vivo* profiling of MWAC-4188 revealed an M^pro^ inhibitor with excellent oral bioavailability (%F: 58) and modest antiviral efficacy in SARS2-infected mice. Although our *in vivo* studies are preliminary, there are several interesting areas for future study of MWAC-4188, such as co-dosing regimens with ritonavir to mitigate CYP3A4 metabolism and/or cellular efflux (supported by our cellular studies) and evaluating different inhibitor dosing schedules to mice to enhance antiviral efficacy.

Drug resistance is a common concern with the development of antiviral agents and resistance to existing clinically used SARS2 M^pro^ inhibitors has been well characterized.^9, 21, 22^ This work helps to address the need for additional therapeutic strategies comprising chemically distinct molecules with unique binding modalities. Our non-covalent M^pro^ inhibitor, MWAC-4188, expands the landscape of potential coronavirus therapeutics and provides an alternative inhibitor chemotype that may complement existing treatments. Finally, given the high sequence conservation of M^pro^ across coronaviruses, the potency and structural novelty of MWAC-4188 makes it a compelling candidate for further preclinical (and possibly clinical) development as a broad-spectrum coronavirus inhibitor.

## EXPERIMENTAL SECTION

### Synthesis and Purification of SARS2 M^pro^ Inhibitors

Experimental details for the synthesis, purification, and characterization of candidate SARS2 M^pro^ inhibitors can be found in the Supporting Information. Compounds were analyzed for purity using reverse-phase HPLC analysis by two methods. Method 1: Zorbax XDB-C18 (4. 6 x 150 mm, 3.5 μm pore), mobile phase A = H_2_O with 0.1% HCOOH, mobile phase B = CH_3_CN, flow rate = 1.0 mL/min. Elution: 95:05 A:B for 0-2 min, gradient 05:95 A:B from 2-20 min, isocratic 05:95 A:B from 20-25 min, gradient to 95:05 A:B from 25-30 min. Wavelengths monitored: 220 and 254 nm. Method 2: Phenomenex Luna-C18 (4. 6 x 150 mm, 5 μm pore), mobile phase A = H_2_O with 0.1% TFA, mobile phase B = CH_3_CN with 0.1% TFA, flow rate = 1.0 mL/min. Elution: 90:10 A:B for 0-2 min, gradient 15:85 A:B from 2-24 min, gradient 05:95 A:B from 24-26 min, isocratic 05:95 A:B from 26-30 min. Wavelengths monitored: 215 and 254 nm. Method 3: Phenomenex Luna-C18 (4. 6 x 150 mm, 5 μm pore), mobile phase A = H_2_O, mobile phase B = CH_3_CN, flow rate = 1.0 mL/min. Elution: gradient 80:20 to 60:40 A:B for 0-2 min, gradient 05:95 A:B from 2-20 min, isocratic 05:95 A:B from 20-25 min. Wavelengths monitored: 215 and 254 nm. All compounds were > 95% pure by analytical, reverse-phase HPLC analysis except for MWAC-3709 (91.3% - 220 nm & 90.8% - 254 nm), MWAC-3708 (90.5% - 220 nm & 89.5% - 254 nm), MWAC-3617 (83.1% - 220 nm & 84.1% - 254 nm), MWAC-3291 (97.3% - 220 nm & 91.8% - 254 nm) and MWAC-2752 (93.0% - 220 nm & 91.0% - 254 nm). The actual purity of each compound is provided in the Supporting Information.

### Recombinant Protein Preparation

M^pro^ was purified as described.^23^ Gene blocks were designed for Golden Gate assembly (New England Biolabs, R0739S) into the pE-SUMO expression vector and contains a BsaI site, the Omicron M^pro^ coding sequence (GenBank: OP054053), a stop codon, and a second BsaI site for cloning into pE-SUMO expression vector. Lyophilized gene blocks were resuspended in molecular-grade water to 100 ng/µL, ligated into the pJET1.2/blunt cloning vector, and transformed into *E. coli* DH10α cells. Positive clones were verified by Sanger sequencing. The verified clone was digested with BsaI restriction enzyme and subcloned into similarly digested pE-SUMO vector and reconfirmed by Sanger sequencing. N-terminal 6XHis-SUMO-tagged M^pro^ wildtype constructs were expressed in *E. coli* BL21(DE3) (New England Biolabs, C2527H). A single colony was grown overnight in 20 mL LB medium supplemented with carbenicillin (Thermo Fisher Scientific, J6194903). 10 mL of this primary culture was used to inoculate 1 L LB medium containing carbenicillin, and cells were grown at 37°C with shaking at 180 rpm until optical density (OD) of 0.6. Protein expression was induced with 0.5 mM IPTG (Thermo Fisher Scientific, 15529019), and the culture was incubated at 18°C for 20 h. Cells were harvested by centrifugation at 6000 × g and resuspended in lysis buffer containing 50 mM Tris pH 8.0, 250 mM NaCl,

5 mM β-mercaptoethanol (Thermo Fisher Scientific, O33461–100), 5 mM imidazole (Thermo Fisher Scientific, A1022122), and 5% glycerol (Thermo Fisher Scientific, A16205AP). Cells were lysed by sonication, and the clarified lysate was passed through Ni-NTA gravity flow affinity column (Thermo Fisher Scientific, R90115). Bound protein was washed using an imidazole gradient and eluted with 300 mM imidazole. Eluted M^pro^ -containing fractions were pooled and treated with Ulp1 SUMO protease to remove the N-terminal 6XHis-SUMO tag. Cleaved M^pro^ was further purified by size-exclusion chromatography using a HiLoad 26/600 Superdex 200 prep-grade column (Cytiva, 28989336) equilibrated in 20 mM Tris-HCl pH 8.0, 150 mM NaCl, and 0.5 mM TCEP. Peak fractions containing purified M^pro^ were pooled, concentrated to 25 mg/mL as determined by UV absorbance using a NanoDrop 8000 spectrophotometer, flash-frozen in liquid nitrogen, and stored at −80°C for biochemical, biophysical, and structural studies.

### M^pro^ Co-crystallization and Structure Determination

SARS2 M^pro^ was co-crystallized with selected MWAC compounds using the sitting-drop vapor-diffusion method. Crystallization trays were set up using an Art Robbins Phoenix robot (Structural Biology Core at the University of Texas at San Antonio). Purified M^pro^ was prepared as described in the protein purification section above. Compound was added to M^pro^ at a final compound concentration of 1 mM and a protein concentration of 20 mg/mL. The M^pro^-compound mixture was incubated on ice for 1 h and centrifuged at 12,000 rpm for 10 min to remove any precipitate before crystallization setup. The M^pro^-compound complex was mixed with crystallization solution in a 1:1 ratio, giving a final drop volume of 0.4 μL. The crystallization conditions for the co-crystals are listed in **Table S4**. Crystals were grown at 18°C and flash-cooled in liquid nitrogen before diffraction data collection. Diffraction data for the co-crystals with MWAC-1871 and MWAC-3075 were collected at the Center for BioMolecular Structure (CBMS) AMX beamline at the National Synchrotron Light Source II (NSLS-II) and beamline BL12-1 at the Stanford Synchrotron Radiation Lightsource (SSRL). Diffraction data for all other co-crystals were collected on a home-source Rigaku MicroMax 007HF X-ray generator equipped with a HyPix 6000HE hybrid photon counting detector, VariMax-VHF optic, and Oxford Cryostream 800.

Diffraction data were processed using AUTOPROC.^24^ Structures were solved by molecular replacement using PHASER,^25^ using coordinates from PDB entry 9MDQ^26^ as the search model. Coot version 0.9.8.86^27^ and PHENIX^28^ version 2.0-5986 was used for iterative model building and refinement, respectively. The final models were validated using composite omit map analysis.^29^ Data collection and refinement statistics are provided in **Tables S1-S3**. Structural visualization and figure preparation were performed using UCSF Chimera version 1.19.^30^

### Biochemical M^pro^ Activity Assay

M^pro^ (from SARS-CoV-2 Omicron, GenBank OP054053) proteolytic activity was analyzed using a fluorescence-based biochemical assay.^9, 12, 31–33^ Cleavage of a quenched fluorescent peptide substrate, DABCYL-KTSAVLQSGFRKM-EDANS (UPBio, V1010-1), via M^pro^ activity yields fluorescence signal. Reactions were carried out in 20 µL reactions in 384-well plates (Greiner Bio-One, 781074) with 5 µM quenched substrate, 50 nM M^pro^ enzyme, 20 mM Tris-HCl, pH 8.0, 150 mM NaCl, 1mM EDTA, 0.05% Tween20, 0.1 mg/mL bovine serum albumin (BSA), 1 mM DTT. For inhibition studies, M^pro^ was incubated at room temperature with various concentrations of chemical (2-fold serial dilution series starting at 100 µM) for 30 min, then substrate was added to initiate the reaction. Relative florescence units were monitored kinetically (1x read per minute) using a Tecan Spark multimode plate reader (Tecan Life Sciences) (Ex. 355 nm / Em. 538 nm). Initial reaction velocities were determined by fitting a linear regression to the initial linear phase (t=0-30 min) of each fluorescence progress curve and calculating the slope (ΔRFU/Δt) using Prism.

### Calculating % M^pro^ Activity in Biochemical Assay

To determine the percent activity of M^pro^ for a compound concentration-series, test well reaction velocity was normalized to the mean initial velocity of vehicle (DMSO treated wells):

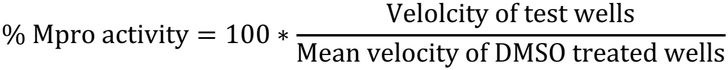

Then, percent M^pro^ activity was plotted as a function of compound concentration, and dose–response curves were fitted by nonlinear regression using a four-parameter logistic equation (variable slope) in [GraphPad Prism, version 11]. M^pro^ inhibition is expressed as IC_50_, which is defined as the compound concentration required to reduce M^pro^ activity by 50%, relative to DMSO treated wells. Each experiment was performed in at least technical duplicate, and IC_50_ values are reported as mean ± SEM from at least two independent biological replicates.

### Cellular M^pro^ Gain-of-Signal (GoS) Assay

M^pro^ proteolytic activity in living cells was measured with a luciferase-based gain-of-signal assay.^9, 12^ Briefly, 3 × 10⁶ 293T cells were seeded in a 10-cm dish and transfected 24 hr later with 2 µg of the Src-M^pro^-Tat-fLuc reporter construct combined with 6 µL of TransIT-X2 transfection reagent (Mirus, MIR2304). Four hours after plasmid delivery, cells were rinsed once with PBS, detached by trypsinization, resuspended in complete growth medium, and counted. The suspension was adjusted to 4 × 10⁵ cells/mL, and 50 µL aliquots were transferred into 96-well plate pre-loaded with 50 µL of growth medium containing 2× the desired compound concentration, yielding a final density of 2 × 10⁴ cells/well at a 1× drug concentration. After an additional 44 hr incubation (48 hr total post-transfection), 50 µL of Bright-Glo reagent (Promega, E2610) was added directly to each well and incubated for 2 min at room temperature before luminescence was recorded using a Tecan Spark multimode plate reader.

Reported signal was converted into percent M^pro^ activity. On each plate, the mean raw luminescence values (RLU) of DMSO-treated transfected wells were defined as 100% activity. Because reporter luminescence increases as M^pro^ is inhibited, percent activity for each compound-treated well was obtained by dividing this vehicle mean by the RLU of that well and multiplying by 100:

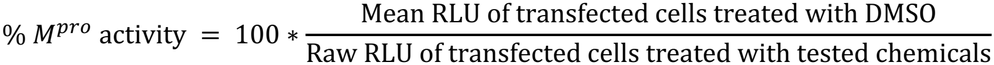

Percent M^pro^ activity was plotted as a function of compound concentration, and dose–response curves were fitted by nonlinear regression using a four-parameter logistic equation (variable slope) in [GraphPad Prism, version 11], with the top and bottom plateaus constrained to 100% and 0%, respectively. Cellular potency is reported as EC_50_, the compound concentration at which M^pro^ activity is reduced to 50%. Each experiment was performed in at least technical duplicate, and EC_50_ values are reported as mean ± SEM from at least two independent biological replicates.

### Competitive Fluorescence Polarization (FP) Assay

A competitive fluorescence polarization (FP) assay was used to determine inhibitor binding affinity to M^pro^.^15^ The binding affinity of the HLB-0535384 fluorescent probe for M^pro^ was first determine using the direct binding assay. This experiment provides K_D_ and SB_80_ value, defined as the concentration where 80% of the tracer is bound, which will be used in the competitive FP assay conditions. M^pro^ concentration of 80 nM was selected to yield approximately 80% probe binding (SB80). A 2x working solution of M^pro^ was prepared in FP assay buffer containing 10 mM Tris pH 8.0, 50 mM NaCl, 1 mM EDTA, 0.5mM TCEP, 0.01% Tween-20. The HLB-0535384 fluorescent probe was added to a final concentration of 25 nM. For each assay well, 9.5 µL of the 2X M^pro^ working solution and 9.5 µL of the HLB-0535384 fluorescent probe solution were added. For the probe-only control wells, 9.5 µL of HLB-0535384 probe solution was mixed with 9.5 µL of FP assay buffer instead of M^pro^. Test compounds were prepared as serial dilutions in DMSO, starting at 100 µM and transferred to assay wells, for a final well volume 20 µL. Control wells contained no compound with 5% DMSO (100% bound reference), probe only with 5% DMSO (0% bound reference) or buffer only for background subtraction. Plates were then incubated on an orbital shaker at 1200 rpm for 2 minutes and then centrifuged at 1000 rpm for 1 minute and left to sit at room temperature for 30 min while binding equilibrium was reached. Fluorescence intensity was monitored once per min using a Tecan Spark multimode plate reader (Ex. 355 nm / Em. 538 nm).

### Calculating Percent Inhibition in FP assay

Inhibition curves were generated by plotting polarization values against compound concentration. IC_50_ values were determined by nonlinear regression analysis and were converted to equilibrium dissociation constants (K_D_) using the Kenakin equation:

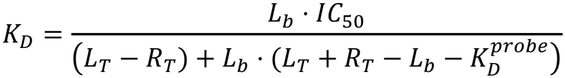

where *L_b_* is the concentration of bound tracer, *L_T_* is the total probe concentration, *R_T_* is the receptor M^pro^ concentration, and 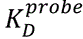 is the dissociation constant of the fluorescent probe.

### Cell lines and Virus

Vero-E6-TMPRSS2-T2A-ACE2 (Vero-E6-AT) cells were obtained from BEI Resources (NR-54970), and 293T cells from ATCC (CRL-3216). Cell lines were maintained in Dulbecco-modified Eagle’s medium (DMEM, high glucose, Thermo Fisher Scientific, 11965092) supplemented with 10% fetal bovine serum (FBS, Biowest, #058N24), 100 U/mL penicillin, and 100 μg/mL streptomycin (Thermo Fisher Scientific, 15140122). Cells were cultured at 37^◦^C in a 5% CO_2_ atmosphere with humidity. Cells were routinely tested for mycoplasma contamination using a MycoAlert® Mycoplasma Detection Kit (Lonza, LT07-318).

A viral stock of recombinant attenuated SARS-CoV-2 (WA1 backbone) with ORF3a and ORF7b deletions and M^pro^ P132H Omicron-like substitution (raSARS2-M^pro^-H132) was produced by transfecting 4 μg of raSARS2-M^pro^-H132 BAC DNA^34^ into semi-confluent Vero-E6-AT cells in a 6-well plate following the Lipofectamine 2000 recommended protocol (Thermo Fisher Scientific, 11-668-019). 24 hrs post-transfection, the existing medium was replaced with fresh DMEM containing 10% FBS and 100 units/mL penicillin/streptomycin. 48 hrs post-infection (hpi), the infected cells were transferred from the 6-well plate into T-75 flasks with fresh growth medium. After 72 hrs, the cytopathic effect (CPE) became prominent and the supernatant was collected, filtered, and aliquoted for storage at -80°C. The viral stock was expanded by inoculating a confluent monolayer of Vero E6-AT cells in a T-75 flask with 10 mL fresh growth medium and 10 µL of viral stock from a prior passage, and it was harvested 1-2 days post-infection (dpi) when a cytopathic effect (CPE) was clear.

### Cytotoxicity Assay

Vero-E6-AT cells were seeded in 96-well plates and treated with test compounds in the absence of virus infection. Compounds were prepared as serial dilutions in DMSO and added to cells at a final DMSO concentration matching that of the vehicle control wells. Cells were incubated with the compounds for 48 h. Cell viability was then measured using the CellTiter-Glo Cell Viability Assay (Promega, G9242) according to the manufacturer’s protocol. Luminescence values were normalized to vehicle-treated cells (100% viability) For each compound, the mean, SEM, and number of replicates (N) at each concentration were entered into [GraphPad Prism, version 11], compound concentrations were log_10_-transformed, and CC_50_ values were calculated by nonlinear regression using the log(inhibitor) vs. response – variable slope (four parameters) model, with the bottom constrained to 0. Where viability did not fall below 50% at the highest concentration tested (100 µM), the CC_50_ is reported as greater than that concentration. The selectivity index (SI) was calculated as CC_50_ divided by the antiviral EC_50_. For compounds with CC_50_ above the highest tested concentration, the SI is reported as a lower limit.

### Relative Binding Free Energy Calculations

Relative binding free energy calculations were performed using AMBER22 as the molecular dynamics engine through an internal automated workflow, easybfe. For each perturbation, simulations were carried out with 16 evenly spaced windows, and a 5 ns production simulation was performed for each window using the ACES enhanced sampling method.^35^ Ligands were parameterized with GAFF2^36^ and AM1-BCC^37, 38^ partial charges, while the protein was described with the ff14sb force field.^39^ The resulting AMBER output files were processed with alchemlyb,^40^ and relative free energies were estimated using the MBAR algorithm.^41^ The binding pose of MWAC-2748 and its analogues were manually modeled from previously reported X-ray structure of CDD-1845 (PDB Code: 7UR9) with PyMOL.^9^

### Antiviral Testing

Confluent monolayers of Vero-E6-AT cells were incubated with different antiviral compounds with 5-fold dilutions using a 20 μM initial concentration over 10 points.^34^ Ensitrelvir (HY-143216) and nirmatrelvir (HY-138687) were obtained from MedChemExpress, whereas ritonavir was procured from Sigma-Aldrich (SML0491). The virus controls (VC) and cell controls (CC) were maintained and tested in parallel. 2 hours prior to infection with raSARS2-M^pro^-H132 (120 PFU/well in a 96-well format), compounds were added individually or in combination. At 4 dpi, the viral supernatants were removed, and a CellTiter-Glo cell viability assay was performed according to the manufacturer’s protocol (Promega, CellTiter-Glo® 2.0 Cell Viability Assay, G9242).

Percent viral inhibition at a single compound concentration was determined by subtracting the mean relative luminescence (RLU) of virus-infected control wells (low control) from all measurements and normalizing the corrected values (test wells) to the mean RLU value of noninfected, DMSO-treated control wells (high control) according to the following equation:

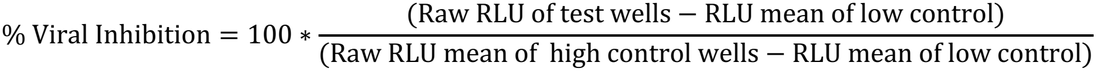

Then, percent viral infection was determined by the following equation:

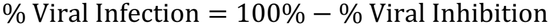

Finally, percent viral inhibition was plotted as a function of compound concentration, and dose–response curves were fitted by nonlinear regression using a four-parameter logistic equation (variable slope) in [GraphPad Prism, version 11], with the top and bottom plateaus constrained to 100% and 0%, respectively. Viral inhibition is expressed as EC_50_, which is defined as the compound concentration required to reduce viral infection by 50%, relative to untreated cells. Each experiment was performed in at least technical duplicate, and EC_50_ values are reported as mean ± SEM from at least two independent biological replicates.

### Hepatic Microsomal Profiling

Microsome stability was evaluated by incubating 1 µM test compound with 0.5-1.0 mg/mL hepatic microsomes in 100 mM potassium phosphate buffer, pH 7.4. The reaction was initiated by adding NADPH (1 mM final concentration). Aliquots were removed at 0, 5, 10, 20, 40, and 60 minutes and added to acetonitrile (5X v:v) to stop the reaction and precipitate the protein. NADPH dependence of the reaction was evaluated with -NADPH samples. At the end of the assay, the samples were centrifuged through a Millipore Multiscreen Solvinter 0.45 µm low binding PTFE hydrophilic filter plate and analyzed by LC-MS/MS. Data was log transformed and represented as half-life and intrinsic clearance.

### ADME/PK Profiling Studies

LogD, kinetic solubility (KS), plasma protein binding (PPB), and Caco-2 permeability assays were performed by Pharmaron (for assay details: https://www.pharmaron.com/services/laboratory-services/dmpk-services/us-lab-services-dmpk-e-store/).

Pharmacokinetics (PK) profiling was performed by Pharmacology Discovery Services (Eurofins) under Animal Use Protocol PK001-08062024. MWAC-4188, MWAC-4189 and MWAC-4190 was formulated in a solution of 10/10/80 DMSO/Tween80/water for p.o. dosing, and a solution of 5/5/90 DMSO/Solutol/PBS for i.v. dosing. Non-fasted, male ICR (CD-1) mice (5 +/- 1 weeks of age; 25 +/- 5 g weight) was used for PK studies with 3 mice per time point. Time points for p.o. dosing was 10, 30, 60, 120, 240, 360, 480 and 1440 min. Time points for i.v. dosing was 3, 10, 30, 60, 120, 240, 480, and 1440 min. Mice were dosed p.o. at 20 mg/kg and i.v. at 4 mg/kg. Blood was taken by cardiac puncture at the designated time points and drawn into K_2_EDTA tubes, mixed, and then kept on ice until centrifugation at 2500 x g for 15 min at 4°C. Plasma was kept frozen ≤ -70°C until analyzed. Plasma samples were analyzed by LC-MS/MS with internal standards to confer drug exposure levels in ng/mL after fitting data to respective calibration curves. PK parameters from the two dosing regimens were analyzed using non-compartmental analysis (NCA) using Phoenix WinNonlin (best-fit mode). Oral bioavailability (%F) was computed.

### Antiviral Efficacy Studies in Mice

This study was performed in strict accordance with the recommendations in the Guide for the Care and Use of Laboratory Animals of the National Institutes of Health (NIH). All animals were handled according to approved institutional animal care and use committee (IACUC) protocols of the University of Louisville (protocol number: 22134). All procedures involving SARS-CoV-2 were conducted in approved biosafety level 2+ or 3 facilities.

C57BL/6 female mice (10 weeks old) were obtained from Charles River Laboratories. They were housed in groups of up to five, given free access to food and water, and kept on a 12-hour light/dark cycle. Mice were lightly anesthetized with ketamine/xylazine and intranasally challenged with 10^4^ PFU of the Omicron subvariant XBB1.5 (hCoV-19/USA/MD-HP40900/2022). 25 mg/kg Nirmatrelvir, ensitrelvir, or MWAC-4188 was administered p.o. daily at -1 to 4 days post infection. Clinical scores and body weight were monitored daily. Mice were euthanized on days 2 and 5 post-infection, and lungs were collected into DMEM and homogenized.

Viral titers in lung tissue were determined by TCID_50_ assay as described.^42^ Briefly, Vero E6-ACE2-TMPRSS2 cells were seeded in 96-well tissue-culture plates and incubated overnight at 37°C. The next day, lung-homogenate supernatants were serially diluted 10-fold in growth medium (DMEM with 5% FBS) and added in quadruplicate to the plates. Cultures were incubated at 37°C in 5% CO₂. At 4 days post-infection, cells were fixed in 10% neutral-buffered formalin and stained with 0.1% crystal violet to assess cytopathic effect. TCID_50_ values were calculated using the Reed–Muench method.

### Associated Content Supporting Information

The Supporting Information is available free of charge at [link to be provided]. Data include experimental details for the synthesis and purification of small molecule inhibitors; materials, methods and supplemental data for X-ray co-crystallography studies of SARS2 M^pro^ with inhibitors; and NMR spectra for synthesized compounds (pdf). SMILES strings and purity measurements are provided for each candidate (MWAC) inhibitor (csv).

### Accession Codes

38EH, MWAC-1871; 38EI, MWAC-3075; 38JO, MWAC-3424; 38JT, MWAC-3817; 38JP, MWAC-3620; 38JR, MWAC-3712; 38JW, MWAC-3897; 38JU, MWAC-3894; 38JV, MWAC-3895; 38JX, MWAC-4011; 38JS, MWAC-3814; 38IC, MWAC-4188; 38ID, MWAC-4189; 38IE, MWAC-4190.

## Corresponding Authors

Daniel A. Harki –

Reuben S. Harris -

## Author Contributions

JV, AD, and RD contributed equally. Conceptualization: DAH, RSH; Methodology: JV, AD, RD, PID, RM, DD, ADT, CS, AC, SAM, RB, GB, RB, RK, KT, MDC, TB, KS, MAE, PCH, YW, THG, REA, AG, RAL, SC, DS, MMM, TP, JZ, SKO, ABT, SZ, DZ, HA, VS, DWY, RSH, DAH; Investigation: JV, AD, RD, RM, DD, ADT, AC, RB, GB, RB, RK, KT, MDC, KS, MAE, PCH, YW, AG, RAL, DS, ABT. Data analysis: JV, AD, RD, PID, RM, DD, ADT, CS, AC, RB, GB, RB, RK, KT, MDC, KS, YW, AG, RAL, DS, JZ, HA, RSH, DAH; Visualization: JV, RM, DAH, RSH; Funding acquisition: RSH; Project administration: DAH, RSH; Supervision: DAH, RSH; Writing – original draft: DAH, RSH; Writing – review & editing: All authors.

## Current Affiliations

Rahul Basu: Amity Institute of Neuropsychology and Neurosciences, Amity University, Uttar Pradesh, 201313, India.

## Supporting information

Supporting Information including Figures and Structures

## Acknowledgments

We thank Megan Tansiongco and Benjamin Cobath for technical assistance, and Yogesh Gupta for sharing instrumentation. This work was supported by National Institute of Allergy and Infectious Disease (NIAID) grant U19-AI171954. Partial salary support for RD was provided by NIAID F31-AI189116. This work is based in part upon research conducted in the Structural Biology Core Facilities, a part of the Institutional Research Cores at the University of Texas Health Science Center at San Antonio supported by the Office of the Vice President for Research, Greehey Children’s Cancer Research Institute and the Mays Cancer Center Drug Discovery and Structural Biology Shared Resource (CPRIT RP210208, CPRIT RP250601, NIH P30-CA054174 and NIH P01-CA275717) and by the Office of the Director, NIH Award Number S15-OD039797, S10-OD030374, and S10-OD030332-01. Mass spectrometry performed at the University of Minnesota was conducted at the Analytical Biochemistry Core Facility of the Masonic Cancer Center, which is supported by NIH P30-CA77598. Some of the X-ray diffraction data were collected at the Center for BioMolecular Structure (CBMS) AMX beamline of NSLS-II and BL12-1 of SSRL, which are supported by NIH P30-GM133893 and P30-GM133894, respectively. This publication includes data collected using beamtime obtained through the NE-CAT BAG proposal #311950. The pharmacokinetic studies on compound MWAC-4188 were supported by the Division of Microbiology and Infectious Diseases (DMID)/NIAID/NIH Preclinical Services (PCS) through Eurofins as a contractor. RSH is an Investigator of the Howard Hughes Medical Institute and the Ewing Halsell President’s Council Distinguished Chair at University of Texas Health San Antonio.

## Abbreviations Used

3CLpro: 3C-Like Protease
ADME: Absorption, Distribution, Metabolism, and Excretion
AViDD: AntiViral Drug Development
BCP: Bicyclo[1.1.1]pentane
BDR: Biochemical Dose Response M^pro^ assay
dpi: days post-infection
DEL: DNA-encoded library
ER: Efflux Ratio
FEP: Free-Energy Perturbation
FP: Fluorescence Polarization
GoS: Gain-of-Signal cellular M^pro^ assay
Hm T_1/2_: Human Hepatic Microsomal Half-Life
HBD: Hydrogen Bond Donor
IC: intrinsic clearance
MERS: Middle East Respiratory Syndrome coronavirus
M^pro^: Main Protease
MWAC: Midwest AViDD Center
Mm T_1/2_: Mouse Hepatic Microsomal Half-Life
P_app_: Apparent Permeability
PL^pro^: Papain-Like Protease
p.o.: *per os* (Oral Dosing)
PK: Pharmacokinetics
PPB: Plasma Protein Binding
raSARS2-M^pro-^H132: Recombinant Attenuated SARS-CoV-2
RBFE: Relative Binding Free Energy
RMSD: Root Mean Square Deviation
SAR: Structure Activity Relationship
SARS-CoV (SARS-CoV-1): Severe Acute Respiratory Syndrome Coronavirus-1
SARS-CoV-2 (SARS2): Severe Acute Respiratory Syndrome Coronavirus-2
SI: Selectivity Index

