## Supporting Information including Figures and Structures for "Development of the Non-covalent SARS-CoV-2 Main Protease (M^pro^) Inhibitor MWAC-4188"

*Corresponding authors: Daniel A. Harki, University of Minnesota, daharki@umn.edu; Reuben S. Harris, University of Texas Health Science Center, rsh@uthscsa.edu

### Table of Contents



| | | |
|---|---|---|
| 1. | Supplementary Tables | S3 |
| 2. | Supplementary Figures | S7 |
| 3. | Structure-activity Relationships for Benzimidazole *N*1 (South Side) Modifications | S10 |
| 4. | Structure-activity Relationships for Benzimidazole 7-Carboxamide (East Side) Derivatives | S26 |
| 5. | Structure-activity Relationships for 2-Benzimidazole (West Side) Modifications | S36 |
| 6. | Structure-activity Relationships for 4-Benzimidazole (Back Pocket) Modifications | S54 |
| 7. | Structure-activity Relationships for Modifications to the Terminal (Southern) Methyl Amide | S61 |
| 8. | Correcting the Cellular Efflux Propensity of MWAC-1871 | S68 |
| 9. | Eastern Aromatic Ring Functionalization Improves Potency | S79 |
| 10. | Combining Favorable Structural Modification from Prior SAR Efforts: Additional South Side Modifications and Tuning of Polarity | S82 |
| 11. | Addressing Isoquinoline (West Side) Metabolism on MWAC-3424 | S97 |
| 12. | $M^{pro}$ Inhibitory Potency, Binding Affinity, and Antiviral Activity of Analogues Containing Favorable Modifications | S112 |
| 13. | HPLC Chromatogram | S128 |
| 14. | Reference | S141 |
| 15. | Characterization Spectra | S142 |

**Table S1. Data collection and refinement statistics for co-crystal structures of $M^{pro}$ with MWAC-1871, MWAC-3075, MWAC-3424, MWAC-3817, MWAC-3620, and MWAC-3712.**

| | $M^{pro}$-1871 | $M^{pro}$-3075 | $M^{pro}$-3424 | $M^{pro}$-3817 | $M^{pro}$-3620 | $M^{pro}$-3712 |
|---|---|---|---|---|---|---|
| **PDB** | 38EH | 38EI | 38JO | 38JT | 38JP | 38JR |
| Wavelength (Å) | 0.92010 | 0.92010 | 1.54184 | 1.54184 | 1.54184 | 1.54184 |
| Resolution range | 33.8 - 2.45<br>(2.81 - 2.45)* | 33.6 - 2.45<br>(2.57 - 2.49) | 60.72- 1.31<br>(1.33 - 1.31) | 37.62 - 1.81<br>(1.84 - 1.81) | 43.71- 2.34<br>(2.38 - 2.34) | 47.21 - 1.52<br>(1.55 -1.52) |
| Space group | $P6_122$ | C2 | C2 | $P2_12_12_1$ | C2 | C2 |
| Unit cell parameters (Å) | 78.0 78.0 294.0,<br>90 90 120 | 334.1 63.3 44.5,<br>90 93.81 90 | 99.3 82.1 51.9,<br>90 114.8 90 | 67.7 100.3 104.5<br>90.0 90.0 90.0 | 98.4 82.5 51.9,<br>90 114.7 90 | 98.2 81.7 52.1<br>90 115.1 90 |
| Total reflections | 47821 (3130) | 114218 (3784) | 557820 (6239) | 521620 (17205) | 314001 (4407) | 314001 (4407) |
| Unique reflections | 7837 (294) | 29930 (1149) | 89287 (3380) | 65314 (3218) | 15714 (620) | 54924 (1906) |
| Multiplicity | 6.1 (8.0) | 3.8 (3.3) | 6.2 (1.8) | 8.0 (5.3) | 9.1 (6.2) | 5.7 (2.3) |
| Completeness (%) | 83.6 (66.50)*<br>38.26 (4.44) | 91.00 (71.2) | 98.6 (74.7) | 100.0 (99.8) | 98.8 (77.0) | 97.0 (67.6) |
| Mean I/sigma(I) | 5.2 (1.9) | 4.4 (1.2) | 14.1 (0.8) | 4.9 (0.9) | 7.4 (0.9) | 14.5 (1.0) |
| Wilson B-factor | 40.37 | 33.60 | 14.60 | 22.39 | 36.74 | 22.71 |
| R-merge | 0.266 (1.163) | 0.177 (0.822) | 0.050 (1.015) | 0.201 (1.537) | 0.206 (1.208) | 0.054 (1.192) |
| R-meas | 0.291 (1.244) | 0.218 (1.141) | 0.053 (1.307) | 0.215 (1.706) | 0.220 (1.309) | 0.059 (1.467) |
| R-pim | 0.117 (0.432) | 0.106 (0.599) | 0.018 (0.810) | 0.074 (0.720) | 0.073 (0.489) | 0.029 (0.982) |
| CC1/2 | 0.986 (0.730) | 0.986 (0.730) | 0.999 (0.423) | 0.994 (0.484) | 0.989 (0.782) | 0.999 (0.416) |
| Reflections used in refinement | 7837 (294) | 29522 (2280) | 89207 (1932) | 65114 (2698) | 15313 (746) | 54497 (1731) |
| Reflections used for R-free | 418 (27) | 1471 (111) | 4609 (101) | 3234 (129) | 2713 (142) | 2758 (102) |
| R-work | 0.2302 (0.3576) | 0.2393 (0.3000) | 0.1575 (0.3499) | 0.1838 (0.3415) | 0.1961 (0.2537) | 0.1647 (0.3038) |
| R-free | 0.2873 (0.4081) | 0.2977 (0.3689) | 0.1841 (0.3441) | 0.2273 (0.3670) | 0.2665 (0.3026) | 0.1974 (0.3274) |
| Number of non-hydrogen atoms | 2441 | 7369 | 2779 | 5278 | 2509 | 2636 |
| macromolecules | 2364 | 7094 | 2341 | 4703 | 2329 | 2343 |
| ligands | 50 | 137 | 45 | 89 | 46 | 46 |
| solvent | 27 | 138 | 393 | 486 | 134 | 247 |
| Protein residues | 304 | 915 | 300 | 607 | 302 | 303 |
| RMS (bonds) | 0.005 | 0.003 | 0.007 | 0.007 | 0.011 | 0.009 |
| RMS (angles) | 1.29 | 0.91 | 0.99 | 1.01 | 1.19 | 1.07 |
| Ramachandran favored (%) | 97.68 | 96.70 | 98.31 | 98.51 | 95.67 | 98.67 |
| Ramachandran allowed (%) | 2.32 | 3.30 | 1.68 | 1.49 | 4.33 | 1.33 |
| Ramachandran outliers (%) | 0 | 0 | 0 | 0 | 0 | 0 |
| Rotamer outliers (%) | 0 | 0 | 0 | 0.96 | 1.56 | 0.38 |
| Clashscore | 11.85 | 5.06 | 1.28 | 2.77 | 4.30 | 2.78 |
| Average B-factor | 45.77 | 68.67 | 23.41 | 29.25 | 46.58 | 35.75 |
| macromolecules | 46.14 | 69.14 | 21.62 | 28.54 | 46.89 | 35.00 |
| ligands | 39.22 | 67.81 | 20.11 | 28.47 | 44.71 | 33.61 |
| solvent | 24.91 | 45.46 | 34.49 | 36.28 | 41.79 | 43.31 |

*ellipsoidal resolution: 0.894a*-0.447b* 3.72 Å, b* 3.72Å, c* 2.45Å. Completeness (%) 83.6 (66.50)

**Table S2. Data collection and refinement statistics for co-crystals of $M^{pro}$ with MWAC-3897, MWAC-3894, MWAC-3895, MWAC-4011, and MWAC-3814.**

| | **$M^{pro}$-3897** | **$M^{pro}$-3894** | **$M^{pro}$-3895** | **$M^{pro}$-4011** | **$M^{pro}$-3814** |
|---|---|---|---|---|---|
| **PDB** | 38JW | 38JU | 38JV | 38JX | 38JS |
| Wavelength (Å) | 1.54184 | 1.54184 | 1.54184 | 1.54184 | 1.54184 |
| Resolution range | 47.16 - 1.75 (1.78 - 1.75) | 37.62 - 1.81 (1.84 - 1.81) | 30.57- 2.03 (2.06- 2.03) | 32.39 - 2.09 (2.12 - 2.09) | 30.47 - 2.32 (2.36 - 2.32) |
| Space group | C2 | $P2_12_12_1$ | C2 | C2 | C2 |
| Unit cell parameters (Å) | 98.7 82.1 52.0<br>90.0 114.9 90.0 | 70.0 240.3 127.8,<br>90.0 90.0 90.0 | 97.2 80.3 51.6<br>90.0 114.2 90.0 | 94.8 81.8 51.6<br>90.0 115.1 90.0 | 98.8 83.2 51.9<br>90.0 115.2 90.0 |
| Total reflections | 280907 (5781) | 716041 (30787) | 98875 (2653) | 174339 (5458) | 81363 (3879) |
| Unique reflections | 37458 (1696) | 88572 (4413) | 23142 (985) | 20944 (1011) | 16553 (847) |
| Multiplicity | 7.5 (3.4) | 8.1 (7.0) | 4.3 (2.7) | 8.3 (5.4) | 4.9 (4.6) |
| Completeness (%) | 99.4(88.6) | 99.2 (100.0) | 99.1 (84.5) | 99.0 (97.5) | 99.9 (100.0) |
| Mean I/sigma(I) | 15.4 (0.9) | 5.2 (1.1) | 6.6 (1.1) | 5.8 (1.1) | 5.8 (1.4) |
| Wilson B-factor | 26.77 | 34.48 | 28.64 | 25.87 | 42.68 |
| R-merge | 0.065 (0.919) | 0.250 (1.650) | 0.130 (0.751) | 0.203 (1.093) | 0.101 (0.734) |
| R-meas | 0.069 (1.075) | 0.268 (1.788) | 0.149 (0.932) | 0.216 (1.204) | 0.113 (0.832) |
| R-pim | 0.024 (0.547) | 0.130 (0.902) | 0.071 (0.540) | 0.072 (0.494) | 0.052 (0.385) |
| CC1/2 | 0.999 (0.673) | 0.990 (0.369) | 0.994 (0.314) | 0.970 (0.783) | 0.993 (0.910) |
| Reflections used in refinement | 37299 (2487) | 88185 (2721) | 23038 (2552) | 20797 (2805) | 16359 (2699) |
| Reflections used for R-free | 1824 (134) | 4387 (155) | 1180 (121) | 1017 (127) | 772 (145) |
| R-work | 0.1603 (0.2908) | 0.1953 (0.3120) | 0.1885 (0.2669) | 0.2172 (0.2943) | 0.1856 (0.2518) |
| R-free | 0.2087 (0.3575) | 0.2543 (0.3408) | 0.2274 (0.3087) | 0.2682 (0.3561) | 0.2271 (0.3061) |
| Number of non-hydrogen atoms | 2660 | 15238 | 2552 | 2506 | 2502 |
| macromolecules | 2332 | 14065 | 2332 | 2361 | 2332 |
| ligands | 44 | 276 | 46 | 45 | 46 |
| solvent | 284 | 897 | 174 | 100 | 124 |
| Protein residues | 301 | 1817 | 301 | 305 | 301 |
| RMS (bonds) | 0.008 | 0.012 | 0.007 | 0.010 | 0.009 |
| RMS (angles) | 1.02 | 1.31 | 1.03 | 1.37 | 1.15 |
| Ramachandran favored (%) | 96.99 | 96.45 | 96.99 | 95.71 | 97.32 |
| Ramachandran allowed (%) | 3.01 | 3.38 | 3.01 | 3.96 | 2.68 |
| Ramachandran outliers (%) | 0 | 0.17 | 0 | 0.33 | 0 |
| Rotamer outliers (%) | 0.39 | 1.92 | 0.77 | 1.15 | 0.77 |
| Clashscore | 3.01 | 4.95 | 2.79 | 5.94 | 5.15 |
| Average B-factor | 35.06 | 39.10 | 33.06 | 37.33 | 52.21 |
| macromolecules | 34.21 | 39.22 | 32.93 | 37.65 | 52.53 |
| ligands | 34.78 | 36.73 | 32.11 | 30.76 | 49.31 |
| solvent | 42.10 | 37.91 | 35.06 | 32.70 | 47.20 |

**Table S3. Data collection and refinement statistics for co-crystals of $M^{pro}$ with MWAC-4188, MWAC-4189, and MWAC-4190.**

| | **$M^{pro}$-4188** | **$M^{pro}$-4189** | **$M^{pro}$-4190** |
|---|---|---|---|
| **PDB** | 38IC | 38ID | 38IE |
| Wavelength (Å) | 1.54184 | 1.54184 | 1.54184 |
| Resolution range | 47.09 - 1.31 (1.33 - 1.31) | 43.58 - 1.35 (1.38 - 1.35) | 44.48 - 1.40 (1.43 - 1.40) |
| Space group | C2 | C2 | C2 |
| Unit cell parameters (Å) | 98.3 82.0 51.8, 90 114.8 90 | 97.8 81.8 51.8, 90 114.6 90 | 97.8 81.1 51.8, 90 114.5 90 |
| Total reflections | 1128855 (19743) | 855390 (14086) | 878499 (15896) |
| Unique reflections | 87183 (4035) | 79056 (3401) | 71366 (3439) |
| Multiplicity | 12.9 (4.9) | 10.8 (4.1) | 12.3 (4.6) |
| Completeness (%) | 98.0 (90.7) | 99.1 (86.2) | 99.8 (97.7) |
| Mean I/sigma(I) | 17.8 (0.8) | 13.7(0.7) | 12.7 (0.9) |
| Wilson B-factor | 15.47 | 16.47 | 17.29 |
| R-merge | 0.060 (1.877) | 0.073 (1.574) | 0.088 (1.578) |
| R-meas | 0.062 (2.085) | 0.076 (1.794) | 0.090 (1.764) |
| R-pim | 0.014 (0.881) | 0.020 (0.838) | 0.021 (0.767) |
| CC1/2 | 1.000 (0.353) | 0.999 (0.351) | 0.999 (0.513) |
| Reflections used in refinement | 86055 (2186) | 78878 (2122) | 70766 (2427) |
| Reflections used for R-free | 4254 (104) | 3937 (109) | 3568 (116) |
| R-work | 0.1593 (0.3347) | 0.1646 (0.3520) | 0.1522 (0.3351) |
| R-free | 0.1864 (0.3701) | 0.1939 (0.3579) | 0.1875 (0.3796) |
| Number of non-hydrogen atoms | 2760 | 2692 | 2617 |
| macromolecules | 2372 | 2350 | 2336 |
| ligands | 47 | 47 | 47 |
| solvent | 341 | 295 | 234 |
| Protein residues | 302 | 302 | 302 |
| RMS (bonds) | 0.007 | 0.006 | 0.007 |
| RMS (angles) | 1.07 | 0.99 | 1.07 |
| Ramachandran favored (%) | 97.67 | 98.33 | 97.67 |
| Ramachandran allowed (%) | 2.33 | 1.67 | 2.33 |
| Ramachandran outliers (%) | 0 | 0 | 0 |
| Rotamer outliers (%) | 0 | 0 | 0 |
| Clashscore | 2.32 | 1.92 | 1.71 |
| Average B-factor | 24.32 | 26.72 | 29.37 |
| macromolecules | 22.72 | 25.30 | 28.40 |
| ligands | 23.63 | 29.46 | 39.47 |
| solvent | 35.57 | 37.63 | 36.96 |

#### Table S4. Co-crystallization conditions.

| $M^{pro}$- MWAC Co-crystals | Screen Conditions | Co-crystallization Conditions |
| --- | --- | --- |
| MWAC-1871 | SaltRx | 0.1 M Tris, pH 8.5, 0.7 M Sodium citrate tribasic dihydrate |
| MWAC-3075 | PEG/Ion 2 | 8% (v/v) Tacsimate, pH 5.0, 20% (w/v) PEG 3,350 |
| MWAC-3424 | Morpheus F9 | 0.12 M monosaccharides, 0.1 M Tris/BICINE pH 8.5, 20% v/v PEG 500 MME, and 10% w/v PEG 20000 |
| MWAC-3817 | Morpheus D1 | 0.12 M alcohols, 0.1 M imidazole/MES pH 6.5, 20% v/v PEG 500 MME, and 10% w/v PEG 20000 |
| MWAC-3620 | MCSG1 F1 | 0.1 M Bis-Tris:HCl pH 6.5, 20% w/v PEG MME 5000 |
| MWAC-3712 | Morpheus A2 | 0.06 M divalents, 0.1 M imidazole/MES pH 6.5, 20% v/v ethylene glycol, and 10% w/v PEG 8000 |
| MWAC-3897 | MCSG1 A2 | 0.1 M CHES:NaOH pH 9.5, 30% w/v PEG 3000 |
| MWAC-3894 | MCSG2 E8 | 0.1 M CHES:NaOH pH 9.5, 20% w/v PEG 8000 |
| MWAC-3895 | MCSG1 A1 | 0.1 M HEPES:NaOH pH 7.5, 20% w/v PEG 8000 |
| MWAC-4011 | MCSG1 A2 | 0.1 M CHES:NaOH pH 9.5, 30% w/v PEG 3000 |
| MWAC-3814 | PGA D1 | 1 M ammonium formate, 0.1 M sodium cacodylate pH 6.5, 8% w/v γ-PGA |
| MWAC-4188 | Morpheus F1 | 0.12 M monosaccharides, 0.1 M imidazole/MES pH 6.5, 20% v/v PEG 500 MME, and 10% w/v PEG 20000 |
| MWAC-4189 | Morpheus E1 | 0.12 M ethylene glycols, 0.1 M imidazole/MES pH 6.5, 20% v/v PEG 500 MME, and 10% w/v PEG 20000 |
| MWAC-4190 | Morpheus H9 | 0.1 M amino acids, 0.1 M Tris/BICINE pH 8.5, 20% v/v PEG 500 MME, and 10% w/v PEG 20000 |

Abbreviations: PEG, polyethylene glycol; MME, monomethyl ether; γ-PGA, poly-γ-glutamic acid; LM, low molecular weight polymer; MPD, 2-methyl-2,4-pentanediol. For Morpheus conditions, the divalent mix contains magnesium chloride hexahydrate and calcium chloride dihydrate. The monosaccharides mix contains D-glucose, D-mannose, D-galactose, L-fucose, D-xylose, and N-acetyl-D-glucosamine.

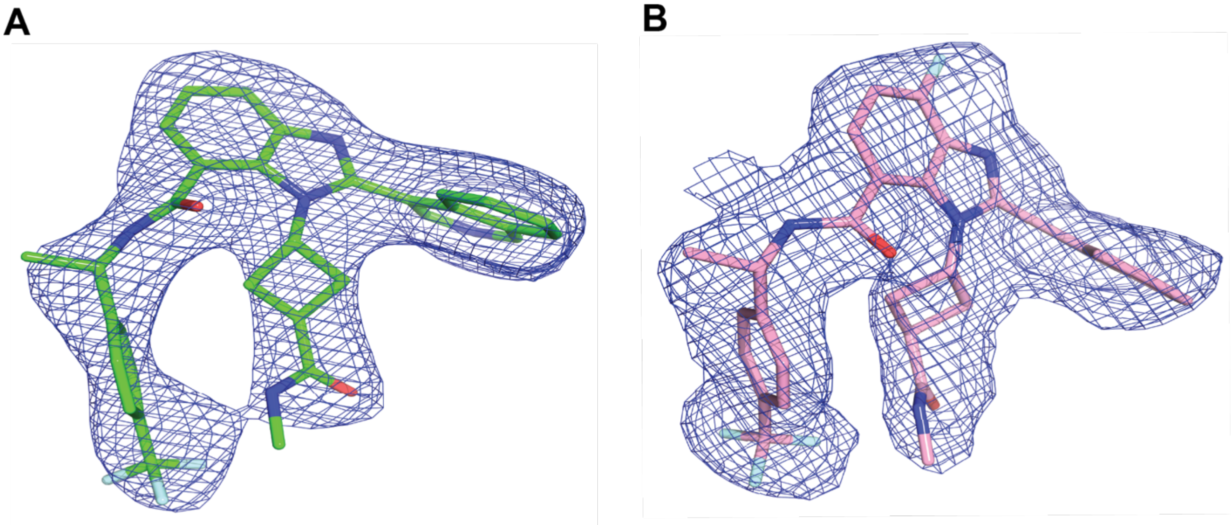


***Figure S1.*** Polder omit map for MWAC-1871 and MWAC-3075 bound to Mpro. (A) Polder electron-density map is shown as blue mesh around MWAC-1871 (green carbon atom) (B) MWAC-3075 (pink carbon atoms). Compounds are shown as sticks, with nitrogen atoms in blue, oxygen atoms in red and fluorine atoms in cyan.

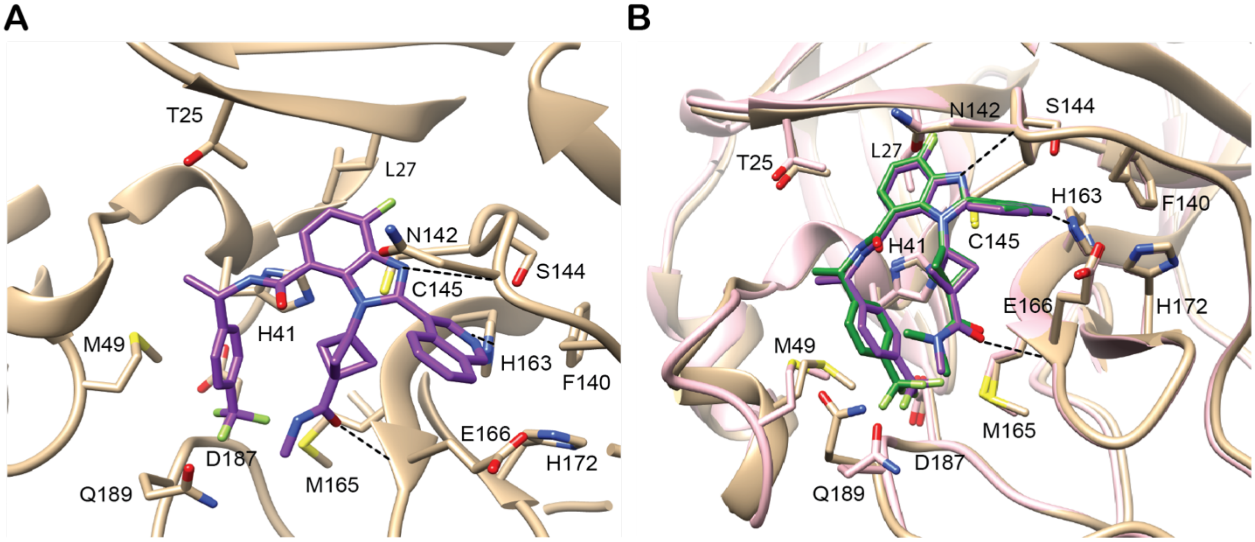


***Figure S2.*** X-ray co-crystal structures of (A) MWAC-3817 (PDB: 38JT) $M^{pro}$ is shown in tan and selected active-site residues are shown as sticks. MWAC-3817 is shown as purple stick. Selected H-bonding and polar interactions are indicated by black dashed lines. (B) Superposition of the $M^{pro}$ co-crystal structure with MWAC-3424 (PDB: 38JO) (protein in pink and ligand in green) and MWAC-3817 (protein in tan and ligand in purple), highlighting their binding orientations and interactions within the active site. Key residues are shown as sticks and labeled, with hydrogen-bonding interactions indicated by black dashed lines.

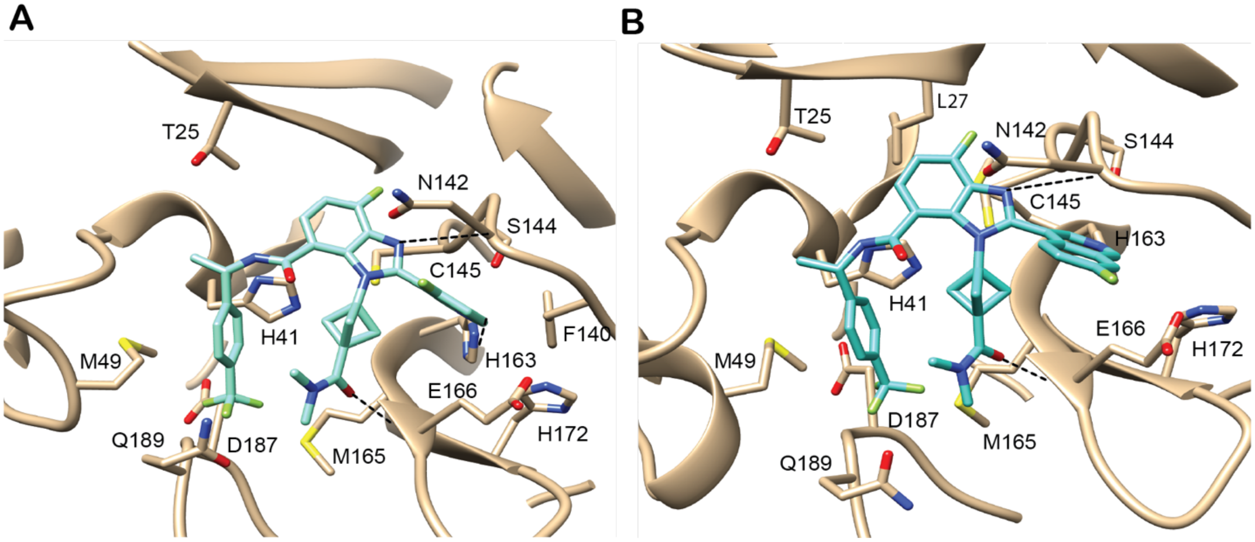


***Figure S3.*** X-ray co-crystal structures of (A) MWAC-3620 (PDB: 38JP), and (B) MWAC-3712 (PDB: 38JR) bound within the active site $M^{pro}$. $M^{pro}$ is shown in tan and selected active-site residues are shown as sticks. MWAC-3620, and MWAC-3712 are shown as aquamarine blue, and cyan sticks, respectively. Selected H-bonding and polar interactions are indicated by black dashed lines.

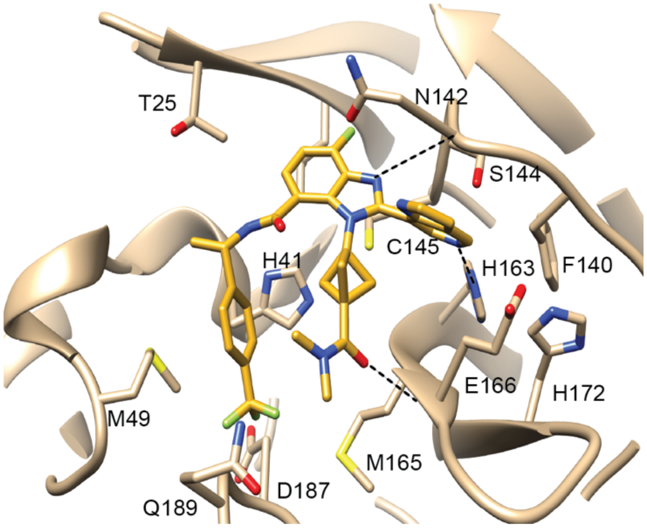


***Figure S4.*** X-ray co-crystal structure of MWAC-3897 (PDB: 38JW) bound within the active site $M^{pro}$. $M^{pro}$ is shown in tan and selected active-site residues are shown as sticks. MWAC-3897 is shown as golden sticks. Selected H-bonding and polar interactions are indicated by black dashed lines.

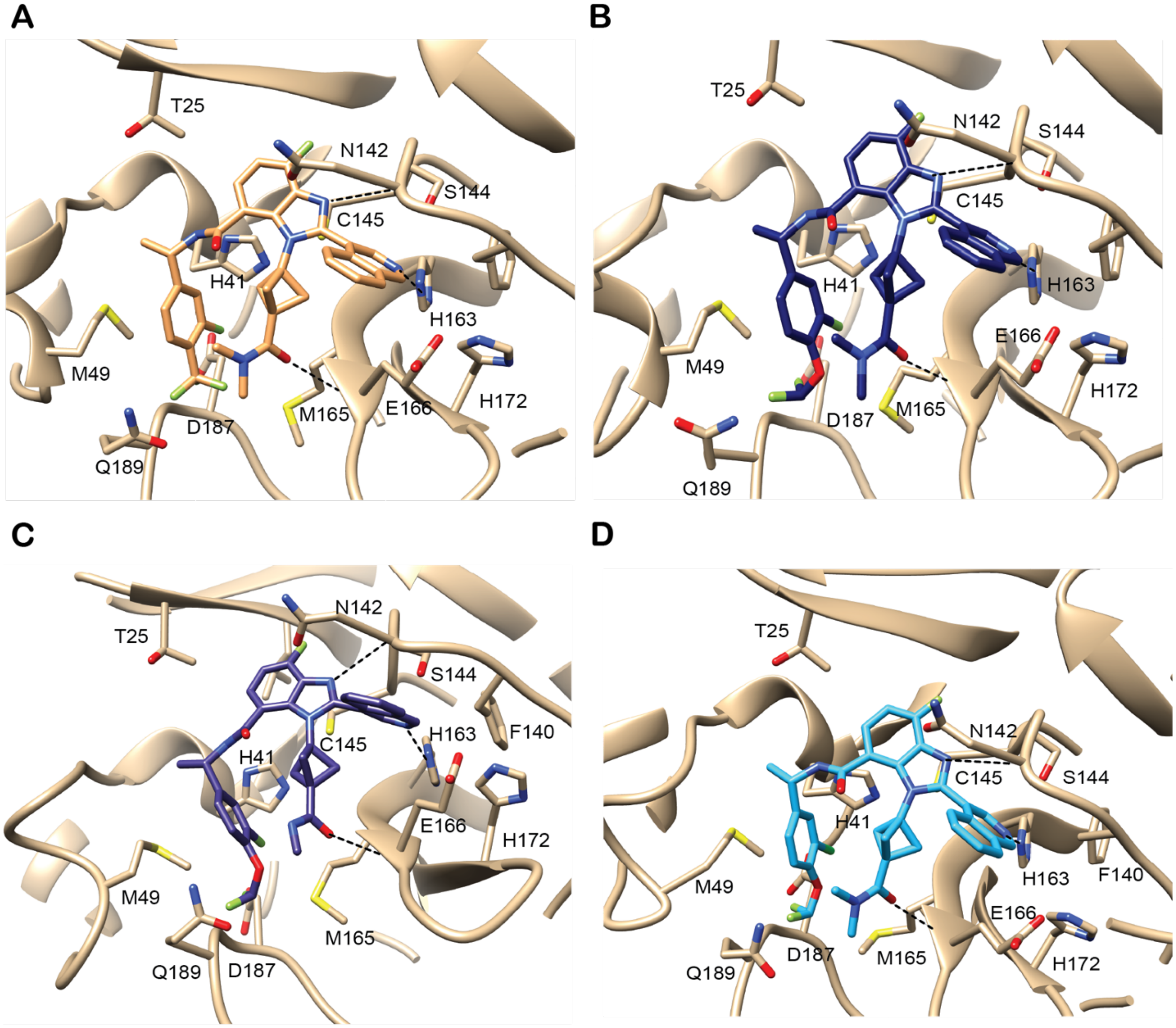


***Figure S5.*** X-ray co-crystal structures of (A) MWAC-3814 (PDB: 38JS), (B MWAC-3895 (PDB: 38JV), (C) MWAC-4011 (PDB: 38JX) and (D) MWAC-3894 (PDB: 38JU) bound within the active site $M^{pro}$. $M^{pro}$ is shown in tan and selected active-site residues are shown as sticks. MWAC-3814, MWAC-3895, MWAC-4011 and MWAC-3894 are shown as sandy brown, navy-blue, slate-blue and sky-blue sticks, respectively. Selected H-bonding and polar interactions are indicated by black dashed lines.

### 3. Structure-activity Relationships for Benzimidazole *N*1 (South Side) Modifications:

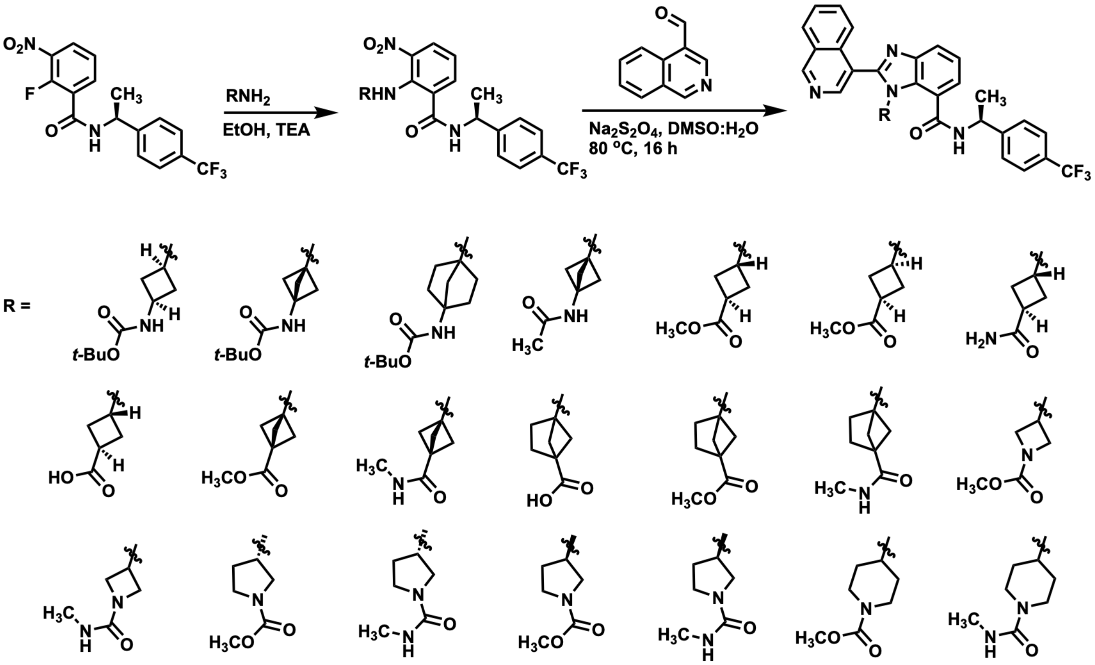


***Scheme 1. Synthesis of benzimidazole N1 (south side) modifications***

#### General Experimental Procedure for SNAr Reactions (A).

##### ((1R,3s)-3-((2-nitro-6-(((S)-1-(4-(trifluoromethyl)phenyl)ethyl)carbamoyl)phenyl)amino)cyclobutyl)carbamate:

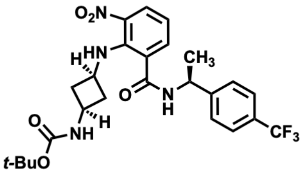


To a stirred solution of *N*-{(*S*)-1-[p-(trifluoromethyl)phenyl]ethyl}2-fluoro-3-nitrobenzamide[1] (478 mg, 1.34 mmol) was dissolved in ethanol (8 mL), *tert*-butyl [(*1s*,*3s*)-3-aminocyclobutyl]carbamate (250 mg, 1.34 mmol) and triethylamine (283 mL, 2.01 mmol) was heated to 45 ºC for 16 h. After completion, the solvent was removed under reduced pressure to give the crude product which was purified by flash chromatography eluent gradient ranging from 0-70% EtOAc in hexanes to yield (*1R*,*3s*)-3-(2-{*N*-(*S*)-1-[p-(trifluoromethyl)phenyl]ethylcarbamoyl}-6-nitrophenylamino)cyclobutyl-2-methyl-2-propanecarbamate (550 mg, 78%) as a yellow solid.

**$^{1}H$ NMR (500 MHz, $CDCl_3$):** δ 8.10 (d, $J$ = 8.4 Hz, 1H), 7.72 (d, $J$ = 7.5 Hz, 1H), 7.64 (d, $J$ = 8.0 Hz, 2H), 7.57 (d, $J$ = 8.6 Hz, 1H), 7.48 (d, $J$ = 8.0 Hz, 2H), 7.02 (d, $J$ = 6.7 Hz, 1H), 6.86 (t, $J$ = 7.9 Hz, 1H), 5.31 (p, $J$ = 7.1 Hz, 1H), 4.63 (s, 1H), 3.65 (s, 1H), 3.46 (s, 1H), 2.80 – 2.55 (m, 2H), 1.75 – 1.62 (m, 2H), 1.60 (d, $J$ = 7.0 Hz, 3H), 1.42 (s, 9H).

**$^{13}C$ NMR (126 MHz, $CDCl_3$):** δ 166.4, 154.8, 146.8, 142.4 (2C), 138.3, 136.2, 130.0 (q, $J_{C-F}$ = 32.7 Hz), 128.9 (2C), 126.6, 125.9 (q, $J_{C-F}$ = 3.8 Hz), 124.0 (q, $J_{C-F}$ = 272.5 Hz), 118.3, 79.6, 49.4, 47.0, 40.8 (2C), 38.8, 28.4 (3C), 21.9.

**$^{19}F$ NMR (471 MHz, $CDCl_3$):** δ -62.53.

**HRMS:** $C_{25}H_{29}F_3N_4O_5$ calc′d $[M+H]^{+}$: 523.2163; found: 523.2159.

#### General Experimental Procedure for Reduction and Cyclization to form Benzimidazole (B).[1]

##### *tert*-butyl ((1*R*,3*s*)-3-(2-(isoquinolin-4-yl)-7-(((*S*)-1-(4-(trifluoromethyl)phenyl)ethyl)carbamoyl)-1*H*-benzo[*d*]imidazol-1-yl)cyclobutyl)carbamate:

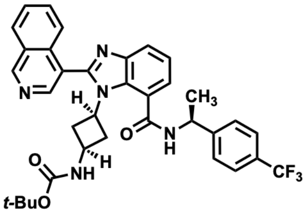


**MWAC-2087**

To a stirred solution of (*1R,3s*)-3-(2-{*N*-(*S*)-1-[p-(trifluoromethyl)phenyl]ethylcarbamoyl}-6-nitrophenylamino)cyclobutyl 2-methyl-2-propanecarbamate (102 mg, 195 µmol) in DMSO : $H_2O$ (4.2 : 0.8 mL) was added 4-isoquinolinecarbaldehyde (46.0 mg, 293 µmol) and disodium dithionite (204 mg, 1.17 mmol) at room temperature under nitrogen. The reaction was heated at 80°C for 16 h. After completion, the reaction was diluted with ethyl acetate (30 mL) and washed with sat. aq $NaHCO_3$ (30 mL) and brine (30 mL). The organic layer was concentrated *in vacuo* to give a crude product, which was purified using flash chromatography with a gradient of 0-10% MeOH in DCM to yield **MWAC-2087** (52.0 mg, 42%) as a white solid.

**$^{1}H$ NMR (500 MHz, $CDCl_3$):** δ 9.38 (s, 1H), 8.80 – 8.70 (m, 1H), 8.09 (d, $J$ = 8.2 Hz, 1H), 7.99 (dd, $J$ = 8.0, 1.1 Hz, 1H), 7.93 – 7.67 (m, 3H), 7.67 (d, $J$ = 8.1 Hz, 2H), 7.59 (d, $J$ = 8.0 Hz, 2H), 7.48 (d, $J$ = 7.4 Hz, 1H), 7.35 (t, $J$ = 7.7 Hz, 1H), 6.50 (d, $J$ = 7.1 Hz, 1H), 5.46 – 5.32 (m, 1H), 4.83 – 4.72 (m, 1H), 4.36 (s, 1H), 3.57 (s, 1H), 2.59 (s, 1H), 2.31 (s, 1H), 2.23 (s, 1H), 1.91 (s, 1H), 1.72 – 1.60 (m, 4H), 1.31 (s, 9H).

**$^{13}C$ NMR (126 MHz, $CDCl_3$):** δ 167.5, 154.6, 154.3, 151.3, 147.1, 144.8, 144.2, 134.2, 132.4, 132.2 (2C), 129.9 (q, $J_{C-F}$ = 32.7 Hz), 128.3, 128.2 (2C), 127.9, 126.7, 125.9 (q, $J_{C-F}$ = 3.7 Hz), 124.1 (q, $J_{C-F}$ = 273.4 Hz), 123.4, 123.2, 122.3, 122.1 (2C), 79.4, 49.5, 47.0, 40.0, 39.6, 39.3, 28.3 (3C), 21.8.

**$^{19}F$ NMR (471 MHz, $CDCl_3$):** δ -62.47.

**HRMS:** $C_{35}H_{34}F_3N_3O_3$ calc′d $[M+H]^+$: 630.2677; found: 630.2683.

##### *tert*-butyl (*S*)-(3-((2-nitro-6-((1-(4-(trifluoromethyl)phenyl)ethyl)carbamoyl)phenyl)amino)bicyclo[1.1.1]pentan-1-yl)carbamate:

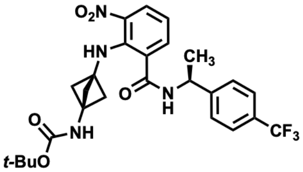


**Synthesized using General Experimental Procedure for SNAr Reaction (A),** yellow solid (728 mg, 80%).

**$^{1}H$ NMR (500 MHz, $CDCl_3$):** δ 9.23 (s, 1H), 8.31 (dd, $J$ = 7.8, 1.7 Hz, 1H), 8.10 (dd, $J$ = 8.1, 1.6 Hz, 1H), 7.61 (d, $J$ = 8.1 Hz, 2H), 7.47 (d, $J$ = 8.0 Hz, 2H), 7.31 (t, $J$ = 8.0 Hz, 1H), 5.29 (p, $J$ = 6.9 Hz, 1H), 4.82 (s, 1H), 1.92 (s, 6H), 1. 60 (d, $J$ = 7.0 Hz, 3H), 1.39 (s, 9H).

**$^{13}C$ NMR (126 MHz, $CDCl_3$):** δ 164.1, 154.7, 147.3, 145.9, 139.2, 137.2, 132.0, 129.8 (q, $J_{C-F}$ = 32.5 Hz), 128.3, 126.7 (2C), 125.9 (q, $J_{C-F}$ = 3.8 Hz), 124.7, 124.1 (q, $J_{C-F}$ = 273.4 Hz), 80.0, 54.1, 52.5, 49.5, 43.5 (3C), 28.4 (3C), 22.4.

**$^{19}F$ NMR (471 MHz, $CDCl_3$):** δ -62.54.

**HRMS:** $C_{26}H_{29}F_3N_4O_5$ calc′d $[M+H]^+$: 535.2163; found: 535.2158.

##### *tert*-butyl (*S*)-(3-(2-(isoquinolin-4-yl)-7-((1-(4-(trifluoromethyl)phenyl)ethyl)carbamoyl)-1*H*-benzo[*d*]imidazol-1-yl)bicyclo[1.1.1]pentan-1-yl)carbamate:

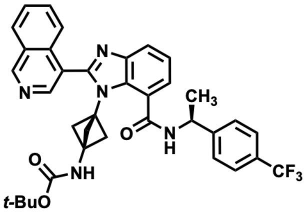


**MWAC-2088**

**Synthesized using General Experimental Procedure for Reduction and Cyclization to form Benzimidazole (B),** white powder (20.0 mg, 20%).

**$^{1}H$ NMR (500 MHz, $CDCl_3$):** δ 9.38 (s, 1H), 8.69 (s, 1H), 8.07 (dd, $J$ = 7.6, 1.5 Hz, 1H), 7.94 (dd, $J$ = 7.9, 1.3 Hz, 1H), 7.82 (d, $J$ = 8.3 Hz, 1H), 7.75 – 7.67 (m, 2H), 7.70 – 7.62 (m, 2H), 7.63 – 7.58 (m, 2H), 7.40 (d, $J$ = 7.4 Hz, 1H), 7.35 (t, $J$ = 7.7 Hz, 1H), 6.52 (t, $J$ = 5.9 Hz, 1H), 5.39 (q, $J$ = 6.8 Hz, 1H), 4.55 (s, 1H), 2.14-2.08 (m, 6H), 1.72 – 1.65 (m, 3H), 1.32 (s, 9H).

**$^{13}C$ NMR (126 MHz, $CDCl_3$):** δ 168.4, 154.4, 153.5, 147.0, 145.1, 144.9, 135.1, 133.1, 131.8, 128.1, 127.1, 125.9, 125.9, 124.9, 123.8, 123.4, 123.3, 122.8, 122.6, 79.9, 56.1, 56.1, 49.9, 49.6, 43.9, 28.3, 21.9.

**$^{19}F$ NMR (471 MHz, $CDCl_3$):** δ -62.46.

**HRMS:** $C_{33}H_{34}F_3N_5O_3$ calc′d $[M+H]^+$: 630.2677; found: 630.2683.

##### *tert*-butyl (*S*)-(4-((2-nitro-6-((1-(4-(trifluoromethyl)phenyl)ethyl)carbamoyl)phenyl)amino)bicyclo[2.2.1]heptan-1-yl)carbamate:

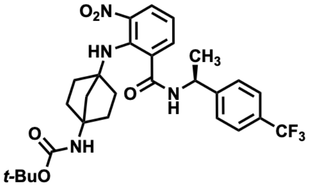


**Synthesized using General Experimental Procedure for SNAr Reaction (A),** yellow solid (680 mg, 86%).

**$^{1}H$ NMR (500 MHz, $CDCl_3$):** δ 9.71 (d, $J$ = 7.1 Hz, 1H), 8.43 – 8.35 (m, 1H), 8.04 (dt, $J$ = 8.1, 1.3 Hz, 1H), 7.63 (d, $J$ = 8.1 Hz, 2H), 7.53 (d, $J$ = 8.0 Hz, 2H), 7.35 (t, $J$ = 8.0 Hz, 1H), 5.65 (s, 1H), 5.36 – 5.30 (m, 1H), 4.64 (s, 1H), 1.78 – 1.72 (m, 2H), 1.70 – 1.65 (m, 4H), 1.52 – 1.42 (m, 7H), 1.39 (s, 9H).

**$^{13}C$ NMR (126 MHz, $CDCl_3$):** δ 164.3, 154.4, 147.5, 147.1, 138.6, 136.4, 133.7, 129.7 (q, $J_{C-F}$ = 32.2 H), 127.8 (2C), 126.9 (2C), 126.6, 125.7 (q, $J_{C-F}$ = 3.7 Hz), 125.1, 125.0, 124.6, 124.0 (q, $J_{C-F}$ = 272.3 Hz), 79.0, 67.7, 58.7, 49.1, 33.7, 28.3 (3C), 21.7

**$^{19}F$ NMR (471 MHz, $CDCl_3$):** -62.48.

**LRMS-ESI (*m/z*):** $C_{28}H_{33}F_3N_4O_5$ calc′d $[M+Na]^+$: 585.24; found: 585.17.

##### *tert*-butyl (*S*)-(4-(2-(isoquinolin-4-yl)-7-((1-(4-(trifluoromethyl)phenyl)ethyl)carbamoyl)-1*H*-benzo[*d*]imidazol-1-yl)bicyclo[2.2.1]heptan-1-yl)carbamate:

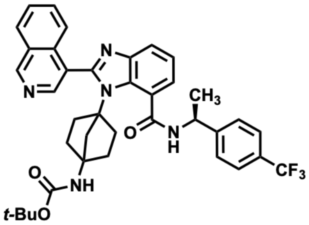


**MWAC-2089**

**Synthesized using General Experimental Procedure for Reduction and Cyclization to form Benzimidazole (B),** white powder (86.0 mg, 25%).

**$^{1}$H NMR (500 MHz, $CDCl_3$)** δ 9.37 (d, $J$ = 2.2 Hz, 1H), 8.66 (d, $J$ = 5.8 Hz, 1H), 8.09 (dd, $J$ = 8.4, 4.1 Hz, 1H), 7.99 (d, $J$ = 9.3 Hz, 1H), 7.91 (dd, $J$ = 7.9, 1.3 Hz, 1H), 7.77 (q, $J$ = 7.4 Hz, 1H), 7.74 – 7.66 (m, 3H), 7.59 (d, $J$ = 8.1 Hz, 2H), 7.45 – 7.36 (m, 1H), 7.30 – 7.24 (m, 1H), 6.59 (d, $J$ = 11.8 Hz, 1H), 5.50 – 5.30 (m, 1H), 4.40 – 4.32 (m, 1H), 2.40 – 1.75 (m, 9H), 1.70 – 1.60 (m, 3H), 1.50 – 1.42 (m, 1H), 1.34 (s, 9H).

**$^{13}$C NMR (126 MHz, $CDCl_3$):** δ 169.3, 153.9, 147.0, 145.2, 144.1, 134.4, 133.4, 131.8, 129.9 (q, $J_{C-F}$ = 32.2 Hz), 128.2, 128.0, 127.9, 126.9 (2C), 126.7 (2C), 126.1, 125.8 (q, $J_{C-F}$ = 3.2 Hz), 125.1, 124.0, 123.7, 123.3, 122.1, 79.3, 67.7, 58.4, 49.6, 49.2, 46.9, 35.7, 34.4, 34.1, 33.8, 28.3 (3C), 21.8.

**$^{19}$F NMR (471 MHz, $CDCl_3$):** δ -62.51.

**HRMS:** $C_{38}H_{38}F_3N_5O_3$ calc'd $[M+H]^+$: 670.3005; found: 670.3015.

#### (*S*)-1-(3-acetamidobicyclo[1.1.1]pentan-1-yl)-2-(isoquinolin-4-yl)-*N*-(1-(4-(trifluoromethyl)phenyl)ethyl)-1*H*-benzo[*d*]imidazole-7-carboxamide:

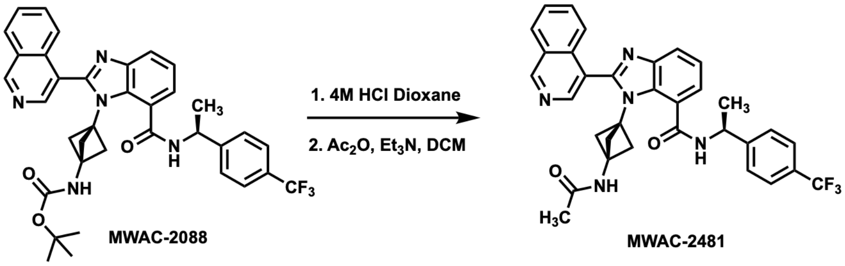


4M HCl in dioxane was added to was added to **MWAC- 2088** (120 mg, 0.187 mmol) and the reaction mixture was stirred at RT for 6 h. After completion, the solvent was evaporated *in vacuo* and the crude solid was dissolved in DCM (5 mL) and triethyl amine (129 μL, 0.935 mmol) was added and stirred for 15 min. After 15 minutes, acetic anhydride (35.0 μL, 0.374 mmol) was added and the reaction mixture was further stirred at RT for 16 h. The reaction mixture was diluted with water and extracted with EtOAc (100 mL) and washed with brine (3 X 50 mL). The organic layer was dried over $Na_2SO_4$ and concentrated using reduced pressure. The crude material was purified using column chromatography with a gradient of 0-20% MeOH in DCM to give the desired product as a white powder (61.0 mg, 55%).

**$^{1}$H NMR (500 MHz, DMSO- $d_6$):** δ 9.55 (d, $J$ = 0.9 Hz, 1H), 9.42 (d, $J$ = 7.7 Hz, 1H), 8.68 (d, $J$ = 3.6 Hz, 1H), 8.31 (dt, $J$ = 8.1, 1.0 Hz, 1H), 8.17 (d, $J$ = 7.0 Hz, 1H), 7.91 – 7.84 (m, 2H), 7.89 - 7.85 (m, 1H), 7.74 (d, $J$ = 8.3 Hz, 2H), 7.70 (d, $J$ = 8.2 Hz, 2H), 7.63 (d, $J$ = 8.4 Hz, 1H), 7.43 – 7.37 (m, 2H), 5.23 (t, $J$ = 7.3 Hz, 1H), 2.10 – 1.94 (m, 6H), 1.65 – 1.58 (m, 3H), 1.54 (d, $J$ = 7.1 Hz, 3H).

**$^{13}$C NMR (126 MHz, DMSO-$d_6$):** δ 168.4, 154.4, 153.0 (2C), 147.2, 145.0, 144.6, 134.9, 132.7, 131.9, 127.6, 129.9 (q, $J_{C-F}$ = 32.7 Hz), 128.3, 128.2 (2C), 128.0, 127.9, 126.7, 125.9, (q, $J_{C-F}$ = 3.2 Hz), 124.7, 124.1 (q, $J_{C-F}$ = 272.2 Hz) 123.8, 123.6 (2C), 123.3, 122.8, 50.2, 49.5, 49.4, 36.1, 26.0, 22.2.

**$^{19}$F NMR (471 MHz, $CDCl_3$):** δ -62.30.

**HRMS:** $C_{33}H_{28}F_3N_5O_2$ calc′d $[M+H]^+$: 584.2268; found: 584.2260.

##### Methyl (1*S*,3*r*)-3-((2-nitro-6-(((*S*)-1-(4-(trifluoromethyl)phenyl)ethyl)carbamoyl)phenyl)amino)cyclobutane-1-carboxylate:

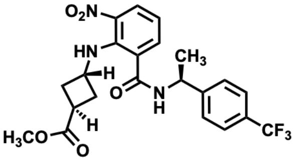


**Synthesized using General Experimental Procedure for SNAr Reaction (A),** white powder (340 mg, 47%).

**$^1H$ NMR (500 MHz, $CDCl_3$):** δ 8.12 (dd, $J$ = 8.4, 1.5 Hz, 1H), 7.75 (d, $J$ = 8.8 Hz, 1H), 7.71 (d, $J$ = 7.5 Hz, 1H), 7.64 (d, $J$ = 8.1 Hz, 2H), 7.51 (d, $J$ = 8.0 Hz, 2H), 6.97 (d, $J$ = 7.6 Hz, 1H), 6.85 (ddd, $J$ = 8.4, 7.5, 1.2 Hz, 1H), 5.35 (p, $J$ = 7.0 Hz, 1H), 4.11 (p, $J$ = 7.5, Hz, 1H), 3.68 (s, 3H), 3.04-2.98 (m, 1H), 2.67 – 2.58 (m, 1H), 2.53 – 2.46 (m, 1H), 2.21 – 2.09 (m, 2H), 1.63 (d, $J$ = 7.0 Hz, 3H).

**$^{13}C$ NMR (126 MHz, $CDCl_3$):** δ 175.6, 166.3, 146.8, 142.4, 138.3, 136.2 (2C), 130.0 (q, $J_{C-F}$ = 32.7 Hz), 129.0, 126.7 (2C), 126.5, 126.0 (q, $J_{C-F}$= 3.2 Hz), 124.1 (q, $J_{C-F}$ = 272.7 Hz), 118.2, 52.0, 51.7, 49.3, 34.8, 32.2, 21.7.

**$^{19}F$ NMR (471 MHz, $CDCl_3$):** δ -62.55.

**HRMS:** $C_{22}H_{22}F_3N_3O_5$ calc′d $[M+H]^+$: 466.1584; found: 466.1580.

##### Methyl (1*S*,3*r*)-3-(2-(isoquinolin-4-yl)-7-(((*S*)-1-(4-(trifluoromethyl)phenyl)ethyl)carbamoyl)-1*H*-benzo[*d*]imidazol-1-yl)cyclobutane-1-carboxylate:

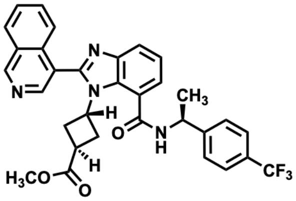


**MWAC-2090**

**Synthesized using General Experimental Procedure for Reduction and Cyclization to form Benzimidazole (B),** white powder (42.0 mg, 10%).

**$^1H$ NMR (500 MHz, $CDCl_3$):** δ 9.37 (s, 1H), 8.75 (s, 1H), 8.09 (d, $J$ = 8.2 Hz, 2H), 7.99 (dd, $J$ = 8.0, 1.2 Hz, 1H), 7.79 (t, $J$ = 8.4 Hz, 1H), 7.71 (t, $J$ = 8.1 Hz, 1H), 7.65 (d, $J$ = 8.1 Hz, 2H), 7.58 (d, $J$ = 8.1 Hz, 2H), 7.47 (d, $J$ = 7.5 Hz, 1H), 7.35 (t, $J$ = 7.8 Hz, 1H), 6.46 (d, $J$ = 7.7 Hz, 1H), 5.45 (p, $J$ = 7.5 Hz, 2H), 3.61 (s, 3H), 2.63 – 2.52 (m, 1H), 2.40 – 2.00 (m, 4H), 1.72 (d, $J$ = 7.0 Hz, 3H).

**$^{13}C$ NMR (126 MHz, $CDCl_3$):** δ 174.6, 167.2, 154.4, 151.2, 147.1, 144.9, 144.4, 134.1, 132.3, 132.2, 129.9 (q, $J_{C-F}$ = 32.7 Hz), 128.3, 128.2, 128.2, 126.8 (2C), 125.9 (q, $J_{C-F}$ = 32.7 Hz), 125., 124.4, 123.4, 124.2 (q, $J_{C-F}$ = 272.1 Hz), 123.1, 123.0, 122.3, 122.2, 52.1, 51.6, 49.5, 32.3 (2C), 21.9.

**$^{19}F$ NMR (471 MHz, $CDCl_3$):** δ -62.50.

**HRMS:** $C_{32}H_{27}F_3N_4O_3$ calc′d $[M+H]^+$: 573.2108; found: 573.2106.

**Methyl (1*R*,3*s*)-3-((2-nitro-6-(((*S*)-1-(4-(trifluoromethyl)phenyl)ethyl)carbamoyl)phenyl)amino)cyclobutane-1-carboxylate:**

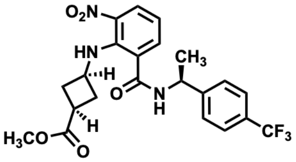


**Synthesized using General Experimental Procedure for SNAr Reaction (A),** white powder (500 mg, 74%).

**$^1H$ NMR (500 MHz, $CDCl_3$):** δ 8.07 (d, $J$ = 7.6 Hz, 1H), 7.73 (d, $J$ = 8.6 Hz, 1H), 7.65 – 7.60 (m, 3H), 7.49 (d, $J$ = 8.0 Hz, 2H), 7.00 (d, $J$ = 7.6 Hz, 1H), 6.79 (t, $J$ = 7.9 Hz, 1H), 5.28 (p, $J$ = 7.2 Hz, 1H), 3.64 (s, 3H), 3.62 – 3.57 (m, 1H), 2.50 – 2.40 (m, 2H), 2.34 (dt, $J$ = 9.7, 6.3 Hz, 1H), 2.17 – 1.98 (m, 2H), 1.59 (d, $J$ = 7.0 Hz, 3H).

**$^{13}C$ NMR (126 MHz, $CDCl_3$):** δ 174.4, 166.7, 147.0, 142.3, 137.6, 136.0, 130.0 (q, $J_{C-F}$ = 32.7 Hz), 128.8, 126.7 (2C), 126.2, 125.9 (q, $J_{C-F}$ = 3.8 Hz), 124.0 (q, $J_{C-F}$ = 272.5 Hz), 117.7, 52.0, 49.4, 49.3, 35.5, 35.4, 30.7, 21.8.

**$^{19}F$ NMR (471 MHz, $CDCl_3$):** δ -62.55.

**HRMS:** $C_{22}H_{22}F_3N_3O_5$ calc′d $[M+H]^+$: 466.1584; found: 466.1582.

**Methyl (1*R*,3*s*)-3-(2-(isoquinolin-4-yl)-7-(((*S*)-1-(4-(trifluoromethyl)phenyl)ethyl)carbamoyl)-1*H*-benzo[*d*]imidazol-1-yl)cyclobutane-1-carboxylate:**

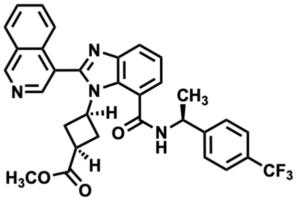


**MWAC-2783**

**Synthesized using General Experimental Procedure for Reduction and Cyclization to form Benzimidazole (B),** white powder (70.0 mg, 11%).

**$^1H$ NMR (500 MHz, $CDCl_3$):** δ 9.35 (s, 1H), 8.76 (s, 1H), 8.07 (d, $J$ = 8.1 Hz, 2H), 7.97 (d, $J$ = 8.0 Hz, 1H), 7.78 (s, 1H), 7.70 (t, $J$ = 7.5 Hz, 1H), 7.63 (d, $J$ = 8.3 Hz, 2H), 7.59 (d, $J$ = 8.3 Hz, 2H), 7.51 (d, $J$ = 7.4 Hz, 1H), 7.35 (t, $J$ = 7.7 Hz, 1H), 6.68 (s, 1H), 5.36 (p, $J$ = 7.1 Hz, 1H), 4.95 (s, 1H), 3.45 (s, 3H), 2.31 (s, 1H), 1.90 -1.74 (m, 4H), 1.70 (d, $J$ = 7.0 Hz, 3H).

**$^{13}C$ NMR (126 MHz, $CDCl_3$):** δ 173.4, 167.3, 154.4, 151.3, 147.0, 145.0, 144.6, 134.1, 132.4, 132.2, 129.9 (q, $J_{C-F}$ = 32.7 Hz), 128.3, 128.2, 128.1, 126.9 (2C), 125.8 (2C), 124.4, 124.2 (q, $J_{C-F}$ = 272.3 Hz), 123.6, 123.0, 122.9, 122.2, 122.0, 51.8, 49.6, 49.2, 34.2, 31.3, 21.9.

**$^{19}F$ NMR (471 MHz, CDCl3):** δ -62.64.

**HRMS:** $C_{32}H_{27}F_3N_4O_3$ calc′d $[M+H]^+$: 573.2108; found: 573.2108.

**1-((1*r*,3*S*)-3-Carbamoylcyclobutyl)-2-(isoquinolin-4-yl)-*N*-((*S*)-1-(4-(trifluoromethyl)phenyl)ethyl)-1*H*-benzo[*d*]imidazole-7-carboxamide:**

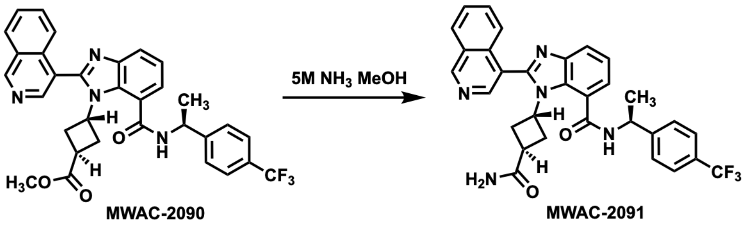

A solution of **MWAC-2090** (132 mg, 225 µmol) in 5 mL of 7N ammonia in methanol was heated in a sealed tube at 80$^{o}$C for 16h. The solvent was evaporated using reduced pressure and the reaction mixture was diluted with water and extracted with EtOAc (100 mL) and washed brine (3 X 50 mL). The organic layer was concentrated under reduced pressure and purified using flash chromatography with a gradient of 0-10% MeOH in DCM to give the desired product as white powder (37.0 mg, 28%).

**$^{1}H$ NMR (500 MHz, $CDCl_3$):** δ 9.51 (s, 1H), 9.19 (s, 1H), 8.73 (s, 1H), 8.30 (d, *J* = 8.2 Hz, 1H), 8.16 (d, *J* = 8.5 Hz, 1H), 7.93 – 7.87 (m, 2H), 7.82 (ddd, *J* = 8.1, 6.8, 1.1 Hz, 1H), 7.73 (d, *J* = 8.1 Hz, 2H), 7.65 (d, *J* = 8.0 Hz, 2H), 7.45 (d, *J* = 7.4 Hz, 1H), 7.36 (t, *J* = 7.7 Hz, 1H), 7.07 (s, 1H), 6.68 (s, 1H), 5.25 (p, *J* = 6.8 Hz, 2H), 2.48 – 2.41 (m, 1H), 2.10 – 2.00 (m, 4H), 1.59 (d, *J* = 7.0 Hz, 3H).

**$^{13}C$ NMR (126 MHz, $CDCl_3$):** δ 175.5, 166.7, 154.1, 150.6, 149.5, 144.2, 144.1, 133.2, 131.9, 131.6, 128.3, 128.1, 127.7, 127.5, 127.3, 126.9 (2C), 125.4, 125.3 (q, $J_{C-F}$ = 32.7 Hz), 124.3, 123.2, 121.7, 121.6, 51.4, 48.7, 32.9 (2C), 21.7.

**$^{19}F$ NMR (471 MHz, $CDCl_3$)** δ -62.46.

**HRMS:** $C_{31}H_{26}F_3N_5O_2$ calc'd $[M+H]^+$: 558.2111; found: 558.2108.

##### (1*S*,3*r*)-3-(2-(Isoquinolin-4-yl)-7-(((*S*)-1-(4-(trifluoromethyl)phenyl)ethyl)carbamoyl)-1*H*-benzo[*d*]imidazol-1-yl)cyclobutane-1-carboxylic acid:

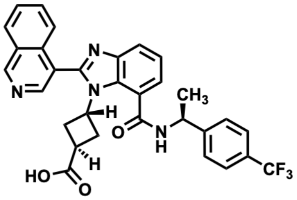



**MWAC-3063**

**Synthesized using General Experimental Procedure for Reduction and Cyclization to form Benzimidazole (B),** white powder (302 mg, 50%).

**$^{1}H$ NMR (500 MHz, $CDCl_3$):** δ 9.33 (s, 1H), 8.71 (s, 1H), 8.41 (d, *J* = 8.5 Hz, 1H), 8.11 (d, *J* = 8.2 Hz, 1H), 8.00 (d, *J* = 8.0 Hz, 1H), 7.89 (t, *J* = 7.7 Hz, 1H), 7.76 (t, *J* = 7.6 Hz, 1H), 7.58 – 751 (m, 5H), 7.36 (t, *J* = 7.8 Hz, 1H), 6.83 (s, 1H), 5.55 (s, 1H), 5.47 – 5.31 (m, 1H), 2.61 (t, *J* = 10.2 Hz, 1H), 2.35 (s, 2H), 2.06 (s, 3H), 1.68 (d, *J* = 6.9 Hz, 3H).

**$^{13}C$ NMR (126 MHz, $CDCl_3$):** δ 176.9, 167.2, 153.3, 150.3, 147.0 (2C) 143.9, 143.0, 134.1, 133.1, 131.9, 129.7 (q, $J_{C-F}$ = 32.5 Hz) 128.7, 128.6, 128.2, 126.7 (4C), 125.8 (q, $J_{C-F}$ = 4.1 Hz) 124.7, 124.0 (q, $J_{C-F}$ = 272.0 Hz), 123.2, 122.5, 122.4, 52.1, 49.4 (2C), 32.5 (2C), 21.6.

**$^{19}F$ NMR (471 MHz, $CDCl_3$):** δ -62.46.

**HRMS (ESI-TOF) m/z:** $[M+H]^+$ calc'd for $C_{31}H_{26}F_3N_4O_3$ 559.1952. found: 559.1929.

##### Methyl (*S*)-3-((2-nitro-6-((1-(4-(trifluoromethyl)phenyl)ethyl)carbamoyl)phenyl)amino)bicyclo[1.1.1]pentane-1-carboxylate:

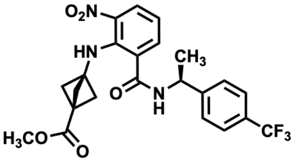



**Synthesized using General Experimental Procedure for SNAr Reaction (A),** white powder (350 mg, 78%).

**$^{1}H$ NMR (500 MHz, $CDCl_3$)** δ 8.95 (d, *J* = 6.9 Hz, 1H), 8.30 (dd, *J* = 7.8, 1.7 Hz, 1H), 8.12 (dd, *J* = 8.2, 1.7 Hz, 1H), 7.62 (d, *J* = 8.2 Hz, 2H), 7.48 (d, *J* = 8.1 Hz, 2H), 7.31 (t, *J* = 8.0 Hz, 1H), 5.31 (p, *J* = 6.9 Hz, 1H), 3.61 (s, 3H), 1.95 (s, 6H), 1.60 (d, *J* = 7.0 Hz, 3H).

**$^{13}C$ NMR (126 MHz, $CDCl_3$)** δ 169.4, 164.3, 147.1, 147.1, 144.8, 138.5, 137.1, 131.8, 129.9 (q, $J_{C-F}$ = 32.7 Hz), 128.4, 126.7 (2C), 126.5, 125.9 (q, $J_{C-F}$ = 3.2 Hz), 124.6, 124.1 (q, $J_{C-F}$ = 272.2 Hz), 53.6, 53.3, 52.0, 49.5, 33.7, 22.2.

**$^{19}F$ NMR (471 MHz, $CDCl_3$)** δ -62.55.

**HRMS:** $C_{23}H_{22}F_3N_3O_5$ calc′d $[M+H]^+$: 478.1584; found: 478.1579.

##### Methyl (*S*)-3-(2-(isoquinolin-4-yl)-7-((1-(4-(trifluoromethyl)phenyl)ethyl)carbamoyl)-1*H*-benzo[*d*]imidazol-1-yl)bicyclo[1.1.1]pentane-1-carboxylate:

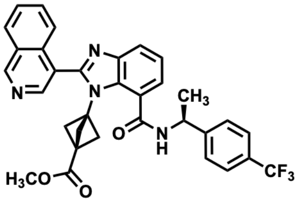


**MWAC-2092**

**Synthesized using General Experimental Procedure for Reduction and Cyclization to form Benzimidazole (B),** white powder (53.0 mg, 8%).

**$^{1}H$ NMR (500 MHz, $CDCl_3$):** δ 9.43 (s, 1H), 8.71 (d, $J$ = 8.7 Hz, 1H), 8.14 (d, $J$ = 8.1 Hz, 1H), 7.96 (dd, $J$ = 7.9, 1.2 Hz, 1H), 7.86 (t, $J$ = 9.3 Hz, 1H), 7.79 (d, $J$ = 5.0 Hz, 1H), 7.74 (ddd, $J$ = 8.0, 6.8, 1.3 Hz, 1H), 7.65 (d, $J$ = 5.2 Hz, 2H), 7.58 (d, $J$ = 8.1 Hz, 2H), 7.43 (t, $J$ = 6.8 Hz, 1H), 7.37 (t, $J$ = 7.7 Hz, 1H), 6.58 (d, $J$ = 7.9 Hz, 1H), 5.42 (d, $J$ = 7.3 Hz, 1H), 3.58 – 3.49 (m, 3H), 2.24 – 2.08 (m, 6H), 1.72 -1.69 (m, 3H).

**$^{13}C$ NMR (126 MHz, $CDCl_3$):** δ 168.8, 168.4, 154.5, 153.0, 146.9, 145.0, 144.6, 135.0, 132.7, 132.0, 129.9 (q, $J_{C-F}$ = 32.7 Hz), 128.3, 128.2, 127.9, 126.9, 126.7, 125.9 (q, $J_{C-F}$ = 3.7 Hz), 124.7, 124.1 (q, $J_{C-F}$ = 272.1 Hz), 123.7, 123.4, 123.3, 122.8, 122.7, 55.5, 51.9, 50.7, 49.4, 34.6 (3C), 22.0.

**$^{19}F$ NMR (471 MHz, $CDCl_3$):** δ -62.52.

**HRMS:** $C_{33}H_{27}F_3N_4O_3$ calc′d $[M+H]^+$: 585.2108; found: 585.2101.

#### General Experimental Procedure for Amide Coupling (C).

##### (*S*)-2-(Isoquinolin-4-yl)-1-(3-(methylcarbamoyl)bicyclo[1.1.1]pentan-1-yl)-*N*-(1-(4-(trifluoromethyl)phenyl)ethyl)-1*H*-benzo[*d*]imidazole-7-carboxamide:

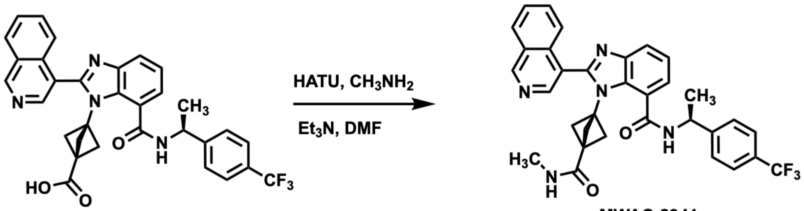


**MWAC-2941**

To a stirred solution of 3-(7-{*N*-(*S*)-1-[p-(trifluoromethyl)phenyl]ethylcarbamoyl}-2-(4-isoquinolyl)-1*H*-1,3-benzimidazol-1-yl)bicyclo[1.1.1]pentane-1-carboxylic acid (200 mg, 351 µmol), methylamine hydrochloride (1/1) (30.8 mg, 456 µmol) and HATU (200 mg, 526 µmol) in DMF (8 mL) was added triethylamine (246 mL, 1.75 mmol) under $N_2$. The reaction mixture was stirred at RT for 24 h. After completion, the reaction mixture was diluted with water and extracted with EtOAc (2 X 100 mL). The organic layer was washed brine (3 X 50 mL), concentrated under reduced pressure, and then the crude product was purified using flash chromatography with a gradient of 0-20% MeOH in DCM to give the desired product as white powder (103 mg, 39%).

**$^{1}$H NMR (500 MHz, $CDCl_3$):** δ 9.37 (d, $J$ = 4.9 Hz, 1H), 8.67 (d, $J$ = 18.0 Hz, 1H), 8.11 – 8.06 (m, 1H), 7.94 (dd, $J$ = 8.0, 1.2 Hz, 1H), 7.85 – 7.68 (m, 3H), 7.65 (d, $J$ = 8.1 Hz, 2H), 7.57 (d, $J$ = 8.1 Hz, 2H), 7.41 (d, $J$ = 7.4 Hz, 1H), 7.35 (t, $J$ = 7.7 Hz, 1H), 6.72 (s, 1H), 5.38 (dt, $J$ = 13.6, 7.0 Hz, 1H), 5.19 (s, 1H), 2.65 – 2.60(m, 3H), 2.15 – 2.03 (m, 6H), 1.68 (d, $J$ = 7.0 Hz, 3H).

**$^{13}$C NMR (126 MHz, $CDCl_3$):** δ 168.4, 154.5, 154.4, 153.0, 147.1, 145.0, 135.0, 134.9, 132.8, 132.7, 132.1, 131.9, 129.9 (q, $J_{C-F}$ = 30.2 Hz), 128.4, 128.3, 128.2, 128.0, 127.9, 126.8, 126.7, 125.9 (q, $J_{C-F}$ = 3.6 Hz), 124.4, 124.7, 123.8, 123.6, 123.3, 122.8, 122.7, 55.0, 50.2, 49.5, 49.4, 36.3, 26.0, 22.2.

**$^{19}$F NMR (471 MHz, $CDCl_3$):** δ -62.48.

**HRMS:** $C_{33}H_{28}F_3N_5O_2$ calc′d $[M+H]^+$: 584.2268; found: 584.2265.

##### Methyl (*S*)-4-((2-nitro-6-((1-(4-(trifluoromethyl)phenyl)ethyl)carbamoyl)phenyl)amino)bicyclo[2.1.1]hexane-1-carboxylate:

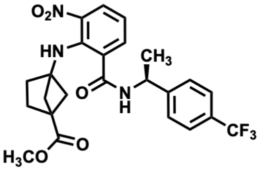


**Synthesized using General Experimental Procedure for SNAr Reaction (A),** (530 mg, 53%).

**$^{1}$H NMR (500 MHz, $CDCl_3$):** δ 9.42 (d, $J$ = 7.2 Hz, 1H), 8.37 (d, $J$ = 7.0 Hz, 1H), 8.07 (d, $J$ = 7.9 Hz, 1H), 7.60 (d, $J$ = 8.0 Hz, 2H), 7.48 (d, $J$ = 8.0 Hz, 2H), 7.34 (t, $J$ = 8.0 Hz, 1H), 5.99 (s, 1H), 5.29 (p, $J$ = 6.4 Hz, 1H), 3.55 (s, 3H), 1.91 – 1.68 (m, 3H), 1.59 – 1.52 (m, 3H), 1.54 – 1.40 (m, 4H), 1.22 (dd, $J$ = 9.3, 6.3 Hz, 1H).

**$^{13}$C NMR (126 MHz, $CDCl_3$):** δ 172.4, 163.9, 147.1, 146.2, 138.8, 136.9, 132.8, 129.89 (q, $J_{C-F}$ = 32.7 Hz), 128.2, 126.8 (2C), 125.89 (q, $J_{C-F}$ = 3.8 Hz), 125.2, 124.0 (q, $J_{C-F}$ = 272.5 Hz), 65.9, 51.7, 49.2, 45.3, 45.2, 44.9, 31.4, 29.5, 21.9.

**$^{19}$F NMR (471 MHz, $CDCl_3$):** δ -62.52.

**HRMS:** $C_{24}H_{24}F_3N_3O_5$ calc′d $[M+H]^+$: 492.1741; found: 492.1737.

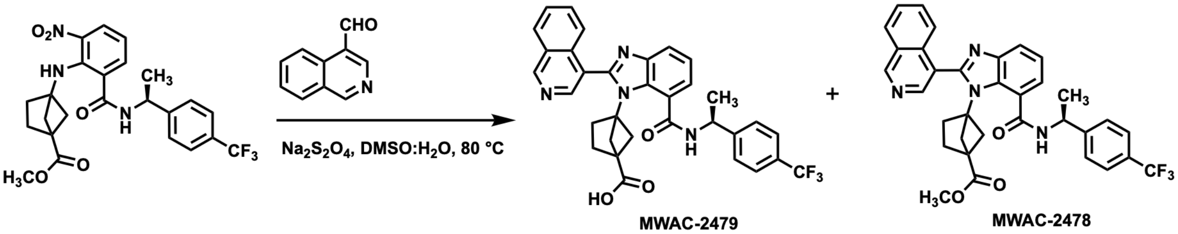


##### (*S*)-4-(2-(Isoquinolin-4-yl)-7-((1-(4-(trifluoromethyl)phenyl)ethyl)carbamoyl)-1*H*-benzo[*d*]imidazol-1-yl)bicyclo[2.1.1]hexane-1-carboxylic acid:

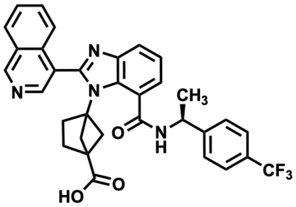


**MWAC-2479**

**Synthesized using General Experimental Procedure for Reduction and Cyclization to form Benzimidazole (B),** white powder (116 mg, 19%). Note: Reaction yielded both products acid as well as ester and we isolated them separately during column chromatography.

**$^{1}$H NMR (500 MHz, DMSO-$d_6$):** δ 12.20 (s, 1H), 9.52 (d, $J$ = 3.8 Hz, 1H), 9.39 (d, $J$ = 4.6 Hz, 1H), 8.70 (d, $J$ = 17.7 Hz, 1H), 8.27 (t, $J$ = 6.8 Hz, 1H), 7.91 –

7.86 (m, 1H), 7.86 – 7.75 (m, 2H), 7.70 – 7.62 (m, 5H), 7.45 – 7.40 (m, 1H), 7.38 (t, $J$ = 7.7 Hz, 1H), 5.18 (dt, $J$ = 15.2, 7.4 Hz, 1H), 2.38 (d, $J$ = 10.3 Hz, 1H), 2.19 – 2.02 (m, 1H), 1.91 – 1.40 (m, 6H), 1.36 – 1.12 (m, 2H), 0.89 (dt, $J$ = 35.3, 7.7 Hz, 1H).

**$^{13}C$ NMR (126 MHz, DMSO-$d_6$):** δ 173.0, 168.0, 154.4, 151.2, 148.8, 144.3, 143.9, 134.0, 131.8, 131.3, 128.2 (2C), 127.7, 127.6, 127.5, 127.1, 125.3 (2C), 124.4, (q, $J_{C-F}$ = 273.4 Hz), 123.9, 123.6, 123.5 (2C), 121.8, 121.6, 61.8, 48.5, 47.1, 46.1, 44.1, 29.6, 28.5, 21.9.

**$^{19}F$ NMR (471 MHz, DMSO-$d_6$):** δ -60.82.

**HRMS:** $C_{33}H_{27}F_3N_4O_3$ calc'd $[M+H]^+$: 585.2108; found: 585.2101.

##### Methyl (*S*)-4-(2-(isoquinolin-4-yl)-7-((1-(4-(trifluoromethyl)phenyl)ethyl)carbamoyl)-1*H*-benzo[*d*]imidazol-1-yl)bicyclo[2.1.1]hexane-1-carboxylate:

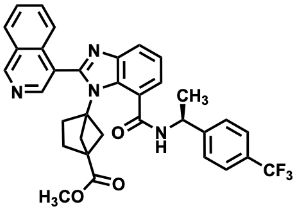


**MWAC-2478**

**Synthesized using General Experimental Procedure for Reduction and Cyclization to form Benzimidazole (B),** white powder (86.0 mg, 14%).

**$^{1}H$ NMR (500 MHz, $CDCl_3$):** δ 9.28 (s, 1H), 8.53 (d, $J$ = 39.7 Hz, 1H), 8.06 – 7.98 (m, 1H), 7.87 (dd, $J$ = 8.1, 1.2 Hz, 1H), 7.81 – 7.72 (m, 1H), 7.69 – 7.60 (m, 2H), 7.58 – 7.41 (m, 4H), 7.36 – 7.30 (m, 2H), 7.23 (t, $J$ = 7.7 Hz, 1H), 5.24 (dt, $J$ = 20.1, 7.3 Hz, 1H), 3.46 (s, 3H), 2.67 – 2.07 (m, 3H), 1.60 – 1.54 (m, 4H), 1.43 – 1.17 (m, 3H), 1.04 – 0.89 (m, 1H).

**$^{13}C$ NMR (126 MHz, $CDCl_3$)** δ 172.1, 168.5, 154.5, 151.1, 146.8, 145.9, 144.1, 134.6, 132.0, 131.8, 129.7 (q, $J_{C-F}$ = 30.2 Hz), 128.1 (2C), 127.3, 127.1, 125.7 (2C), 124.8, 124.0 (q, $J_{C-F}$ = 273.4 Hz), 123.8, 123. 7, 123.5, 123.1, 122.7, 122.2, 62.7, 51.6, 49.6, 48.7, 46.4, 44.3, 30.0, 28.9, 22.0.

**$^{19}F$ NMR (471 MHz, $CDCl_3$):** δ -62.58.

**HRMS:** $C_{34}H_{29}F_3N_4O_3$ calc'd $[M+H]^+$: 599.2265; found: 599.2260.

##### (*S*)-2-(Isoquinolin-4-yl)-1-(4-(methylcarbamoyl)bicyclo[2.1.1]hexan-1-yl)-*N*-(1-(4-(trifluoromethyl)phenyl)ethyl)-1*H*-benzo[*d*]imidazole-7-carboxamide:

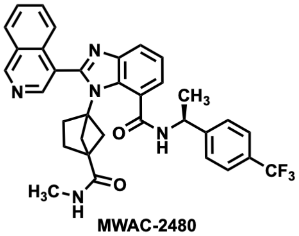


**MWAC-2480**

**Synthesized using General Experimental Procedure for Amide Coupling (C),** white powder (54.0 mg, 66%, mixture of isomers).

**$^{1}H$ NMR (500 MHz, $CDCl_3$):** δ 9.52 (d, $J$ = 4.2 Hz, 1H), 9.36 (t, $J$ = 8.2 Hz, 1H), 8.69 (d, $J$ = 15.1 Hz, 1H), 8.28 (dd, $J$ = 8.4, 4.0 Hz, 1H), 7.90 – 7.76 (m, 3H), 7.76 – 7.62 (m, 5H), 7.40 (dt, $J$ = 21.1, 8.0 Hz, 2H), 7.35 – 7.16 (m, 1H), 5.17 (q, $J$ = 7.4 Hz, 1H), 2.53 (d, $J$ = 13.0 Hz, 1H), 2.44 – 2.32 (m, 3H), 2.12 (s, 1H), 1.82 – 1.42 (m, 6H), 1.30 – 1.10 (m, 2H), 0.91 (d, $J$ = 26.6 Hz, 1H).

**$^{13}C$ NMR (126 MHz, $CDCl_3$):** δ 170.6, 167.9, 154.3, 151.2, 148.9, 143.8, 134.0, 131.7, 131.3, 128.1 (2C), 127.6, 127.3, 127.2, 127.0, 125.2 (2C), 124.5 (q, $J_{C-F}$ = 273.4 Hz), 124.4, 123.7, 123.8, 123.5 (2C), 121.7, 121.5, 61.7, 48.5, 47.3, 46.0, 45.5, 29.5, 28.9, 25.2, 22.0.

**$^{19}F$ NMR (471 MHz, $CDCl_3$):** δ -62.48.

**HRMS:** $C_{34}H_{30}F_3N_5O_2$ calc′d $[M+H]^+$: 598.2424; found: 598.2420.

##### *tert*-Butyl (*S*)-3-((2-nitro-6-((1-(4-(trifluoromethyl)phenyl)ethyl)carbamoyl)phenyl)amino)azetidine-1-carboxylate:

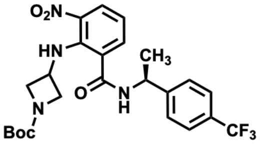


**Synthesized using General Experimental Procedure for SNAr Reaction (A),** orange sticky solid (281 mg, 98%). Used as crude material in the subsequent reaction step.

**$^1H$ NMR (400 MHz, $CDCl_3$):** δ 8.13 (dd, *J* = 8.4, 3.0 Hz, 1H), 7.65 (d, *J* = 8.1 Hz, 2H), 7.60 (d, *J* = 7.9 Hz, 1H), 7.50 (d, *J* = 8.0 Hz, 2H), 6.82 (t, *J* = 8.2 Hz, 1H), 6.53 (d, *J* = 7.5 Hz, 1H), 5.28 (q, *J* = 7.4 Hz, 1H), 4.31 – 3.99 (m, 3H), 3.94 (t, *J* = 5.9 Hz, 1H), 3.78 – 3.65 (m, 2H), 1.62 (d, *J* = 5.9 Hz, 3H), 1.43 (s, 9H).

**$^{19}F$ NMR (376 MHz, $CDCl_3$):** δ -62.55 (3F).

**LRMS-ESI (*m/z*):** $[M+H]^+$ 509.20; $[M-H]^-$ 507.20.

#### General Experimental Procedure for Reduction, Cyclization to form Benzimidazole Followed by Carbamate Formation (D).

##### Methyl (*S*)-3-(2-(isoquinolin-4-yl)-7-((1-(4-(trifluoromethyl)phenyl)ethyl)carbamoyl)-1*H*-benzo[*d*]imidazol-1-yl)azetidine-1-carboxylate:

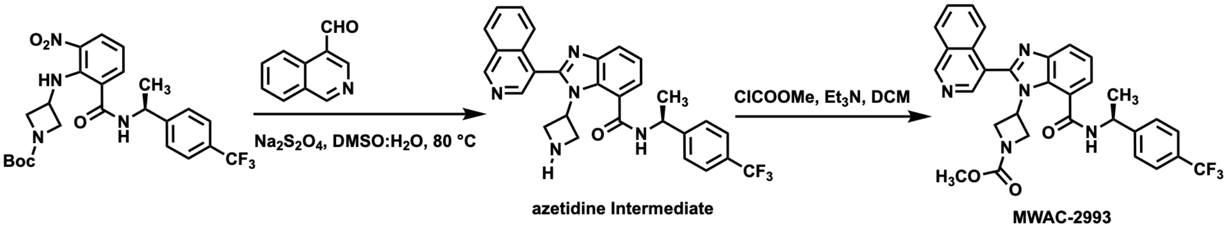


To a stirred solution of *tert*-butyl (*S*)-3-((2-nitro-6-((1-(4-(trifluoromethyl)phenyl)ethyl)carbamoyl)phenyl)amino)azetidine-1-carboxylate (280 mg, 551 μmol) in DMSO:$H_2O$ (4.2:0.8 mL) was added 4-isoquinolinecarbaldehyde (112 mg, 716 μmol) and disodium dithionite (382 mg, 2.20 mmol) at room temperature under a nitrogen atmosphere. The reaction was heated to 80°C for 16 h. After completion, the reaction was diluted with ethyl acetate (30 mL) and washed with sat. aq $NaHCO_3$ (30 mL) and brine (30 mL). The organic layer was concentrated to give the crude product, which was purified using flash chromatography with a gradient of 0-10% MeOH in DCM to yield azetidine intermediate (208 mg, 71%). The obtained amine intermediate (40.0 mg, 77.9 μmol) was dissolved in DCM (5 mL) followed by addition of $Et_3N$ (21.8 μL, 155 μmol). The reaction mixture was cooled to 0°C then methyl chloroformate (7.20 μL, 93.4 μmol) was added, warmed to room temperature and stirred for 16h. The reaction was quenched with a saturated aqueous $NaHCO_3$ (1 mL) and extracted with DCM (3 X 20 mL). The combined organic layers were washed with a saturated aqueous $NaHCO_3$ (20 mL), water (20 mL) and brine (20 mL), dried over $Na_2SO_4$ and evaporated under reduced pressure to give crude product which was purified by column chromatography 0-10% MeOH in DCM to afford **MWAC-2993** as white powder (10.0 mg, 22%).

**$^{1}$H NMR (400 MHz, $CDCl_3$):** δ 9.38 (s, 1H), 8.72 (s, 1H), 8.24 (s, 1H), 8.11 (d, *J* = 8.1 Hz, 1H), 8.06 – 7.99 (m, 1H), 7.83 (t, *J* = 7.5 Hz, 1H), 7.73 (t, *J* = 7.5 Hz, 1H), 7.67 (d, *J* = 8.2 Hz, 2H), 7.58 (d, *J* = 8.2 Hz, 2H), 7.51 (d, *J* = 7.5 Hz, 1H), 7.37 (t, *J* = 7.8 Hz, 1H), 6.63 (d, *J* = 7.5 Hz, 1H), 5.48 (s, 1H), 5.38 (pent, *J* = 7.0 Hz, 1H), 3.88 (s, 1H), 3.78 – 3.54 (m, 2H), 3.48 (s, 3H), 1.72 (d, *J* = 7.0 Hz, 3H), 1.60 (s, 1H).

**$^{13}$C NMR (126 MHz, DMSO-$d_6$):** δ 166.2, 155.8, 154.4, 150.2, 149.2, 144.0, 143.9, 132.8, 132.0, 131.8, 128.3, 128.3, 127.8, 127.7, 127.3, 127.0, 125.6, 125.3, 125.3, 124.6, 123.5, 122.9, 122.4, 122.1, 122.1, 121.8, 51.6, 48.7, 47.2, 40.1, 22.0.

**$^{19}$F NMR (376 MHz, DMSO-$d_6$):** δ-60.87 (s,3H).

**LRMS-ESI (*m/z*):** $[M+H]^+$ 574.3; $[M-H]^-$ 572.2.

#### General Experimental Procedure for Reduction, Cyclization to form Benzimidazole followed by Urea formation (E).

##### (*S*)-2-(Isoquinolin-4-yl)-1-(1-(methylcarbamoyl)azetidin-3-yl)-*N*-(1-(4-(trifluoromethyl)phenyl)ethyl)-1*H*-benzo[*d*]imidazole-7-carboxamide:

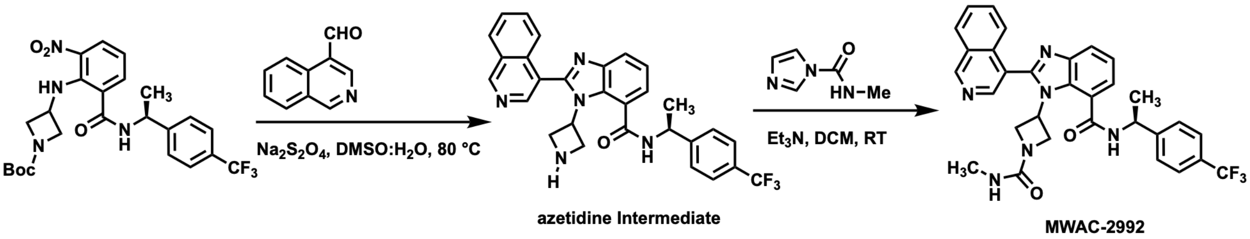


To a stirred solution of *tert*-butyl (*S*)-3-((2-nitro-6-((1-(4-(trifluoromethyl)phenyl)ethyl)carbamoyl)phenyl)amino)azetidine-1-carboxylate (280 mg, 551 µmol) in DMSO : $H_2O$ (4.2 : 0.8 mL) was added 4-isoquinolinecarbaldehyde (112 mg, 716 µmol) and disodium dithionite (382 mg, 2.20 mmol) at room temperature under nitrogen. The reaction was heated to 80°C for 16 h. After completion, the reaction was diluted with ethyl acetate (30 mL) and washed with sat. aq $NaHCO_3$ (30 mL) and brine (30 mL). The organic layer was concentrated *in vacuo* to give crude product, which was purified using flash chromatography with a gradient of 0-10% MeOH in DCM to yield azetidine intermediate (208 mg, 71%). The obtained amine intermediate (40.0 mg, 77.9 µmol) was dissolved in DCM (5 mL) followed by addition of N-methyl-1H-imidazole-1-carboxamide (29.2 mg, 233 µmol) and triethylamine (546 µL 390 µmol). The mixture stirred at room temperature for 16h. The reaction was diluted with water (10 mL) and extracted with extracted with DCM (3 X 20 mL). The combined organic layers were washed with a saturated aqueous $NaHCO_3$ (20 mL), water (20 mL) and brine (20 mL), dried over $Na_2SO_4$ and evaporated under reduced pressure to give crude product, which was purified by column chromatography 0-10% MeOH in DCM to afford **MWAC-2992** as white powder (31.0 mg, 70%).

**$^{1}$H NMR (400 MHz, DMSO-$d_6$):** δ 9.52 (s, 1H), 9.34 (d, *J* = 7.6 Hz, 1H), 8.74 (s, 1H), 8.31 (d, *J* = 8.1 Hz, 1H), 8.25 (s, 1H), 7.98 – 7.88 (m, 2H), 7.83 (t, *J* = 8.0 Hz, 1H), 7.71 (q, *J* = 8.4 Hz, 4H), 7.57 (dd, *J* = 7.5, 1.1 Hz, 1H), 7.40 (t, *J* = 7.8 Hz, 1H), 6.00 (d, *J* = 4.8 Hz, 1H), 5.33 – 5.21 (m, 2H), 3.64 (t, *J* = 7.9 Hz, 1H), 3.56 – 3.37 (m, 3H), 2.31 (d, *J* = 4.5 Hz, 3H), 1.57 (d, *J* = 7.1 Hz, 3H).

**$^{13}C$ NMR (126 MHz, DMSO-$d_6$):** δ 166.1, 159.5, 154.4, 150.3, 149.3, 144.0, 144.0, 132.8, 132.0, 131.8, 128.3, 128.2, 127.9, 127.6, 127.3, 126.9, 125.6, 125.3, 125.3, 123.5, 122.9, 122.5, 122.1, 122.1, 121.8, 48.8, 47.2, 26.7, 26.0, 22.1.

**$^{19}F$ NMR (376 MHz, DMSO-$d_6$):** δ -60.81 (3F).

**LRMS-ESI (*m/z*):** $[M+H]^+$ 573.16; $[M+HCOO^-]^-$ 617.24.

##### *tert*-Butyl (*R*)-3-((2-nitro-6-(((*S*)-1-(4-(trifluoromethyl)phenyl)ethyl)carbamoyl)phenyl)amino)pyrrolidine-1-carboxylate

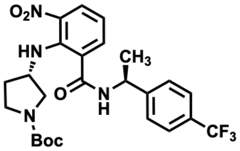


**Synthesized using General Experimental Procedure for SNAr Reaction (A),** orange sticky solid (219 mg, 99%). Used crude in the next step.

**$^1H$ NMR (400 MHz, $CDCl_3$):** δ 8.15 (dd, *J* = 8.4, 1.7 Hz, 1H), 7.78 (t, *J* = 9.3 Hz, 1H), 7.64 – 7.59 (m, 2H) 7.53 – 7.47 (m, 2H), 7.19 (d, *J* = 7.7 Hz, 1H), 6.94 (m, 1H), 5.40 – 5.27 (m, 1H), 4.00 – 3.68 (m, 1H), 3.38 (m, 2H), 3.29 – 3.03 (m, 3H), 2.07 – 1.91 (m, 1H), 1.78 (m, 1H), 1.61 (d, *J* = 7.0 Hz, 3H), 1.43 (d, *J* = 5.3 Hz, 9H).

**$^{19}F$ NMR (376 MHz, $CDCl_3$):** δ -62.53 (3F).

**LRMS-ESI (*m/z*):** $[M+H]^+$ 523.15; $[M-H]^-$ 521.20.

##### Methyl (*S*)-3-(2-(isoquinolin-4-yl)-7-(((*S*)-1-(4-(trifluoromethyl)phenyl)ethyl)carbamoyl)-1*H*-benzo[*d*]imidazol-1-yl)pyrrolidine-1-carboxylate:

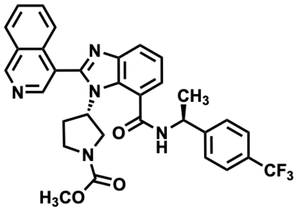


**MWAC-2994**

**General Experimental Procedure for Reduction, Cyclization to form Benzimidazole Followed by Carbamate Formation (D),** white powder (19.0 mg, 57%).

**$^1H$ NMR (400 MHz, DMSO-$d_6$):** δ 9.51 (s, 1H), 9.44 (t, *J* = 7.0 Hz, 1H), 8.69 (d, *J* = 3.4 Hz, 1H), 8.34 – 8.23 (m, 1H), 7.86 (dd, *J* = 7.6, 1.6 Hz, 1H), 7.83 – 7.75 (m, 2H), 7.74 – 7.58 (m, 4H), 7.48 – 7.36 (m, 3H), 5.21 (p, *J* = 7.1 Hz, 1H), 5.11 – 4.87 (m, 1H), 3.53 – 3.36 (m, 3H), 2.80 – 2.56 (m, 4H), 1.85 (s, 2H), 1.51 (d, *J* = 7.1 Hz, 3H).

**$^{13}C$ NMR (126 MHz, DMSO-$d_6$):** δ 167.3, 154.3, 153.5, 149.2, 144.0, 143.5, 143.4, 134.2, 131.9, 128.2, 128.1, 127.7, 127.5, 127.0, 125.6, 125.3, 125.3, 123.8, 123.3, 123.0, 121.9, 121.3, 56.0, 55.1, 51.8, 48.7, 43.8, 43.1, 21.7.

**$^{19}F$ NMR (376 MHz, DMSO- $d_6$):** (*atropisomers observed*) δ -60.87 (*atr 1*, 1.5F), -60.93 (*atr 2*, 1.5F).

**LRMS-ESI (*m/z*):** $[M+H]^+$ 588.40; $[M-H^-]^-$ 586.25.

##### 2-(Isoquinolin-4-yl)-1-((*S*)-1-(methylcarbamoyl)pyrrolidin-3-yl)-*N*-((*S*)-1-(4-(trifluoromethyl)phenyl)ethyl)-1*H*-benzo[*d*]imidazole-7-carboxamide:

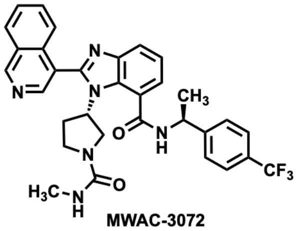


MWAC-3072

**General Experimental Procedure for Reduction, Cyclization to form Benzimidazole Followed by Urea Formation (E),** white powder (10.0 mg, 21%).

**$^{1}H$ NMR (400 MHz, DMSO- $d_6$):** δ 9.51 (s, 1H), 9.41 (d, $J$ = 7.8 Hz, 1H), 8.65 (s, 1H), 8.31 – 8.23 (m, 1H), 7.86 (dd, $J$ = 7.1, 2.1 Hz, 1H), 7.72 (d, $J$ = 8.4 Hz, 2H), 7.67 (d, $J$ = 8.3 Hz, 2H), 7.49 – 7.35 (m, 3H), 5.71 (d, $J$ = 4.8 Hz, 1H), 5.22 (p, $J$ = 7.1 Hz, 1H), 5.02 (p, $J$ = 8.2 Hz, 1H), 3.47 (dd, $J$ = 10.5, 8.2 Hz, 1H), 3.38 (d, $J$ = 8.6 Hz, 1H), 2.65 (t, $J$ = 7.0 Hz, 2H), 2.41 (d, $J$ = 4.4 Hz, 3H), 1.86 (s, 2H), 1.50 (d, $J$ = 7.0 Hz, 3H).

**$^{13}C$ NMR (126 MHz, DMSO- $d_6$):** δ 167.3, 156.2, 154.4, 149.9, 149.1, 149.1, 143.9, 143.4, 134.3, 131.9, 131.4, 128.2, 128.1, 127.7, 127.5, 127.3, 126.9, 125.6, 125.3, 125.3, 123.9, 123.4, 123.2, 123.1, 122.9, 121.9, 121.2, 55.5, 49.2, 48.6, 43.1, 29.6, 26.7, 21.6.

**$^{19}F$ NMR (376 MHz, DMSO- $d_6$):** δ-60.83 (s,3H).

**LRMS-ESI (*m/z*):** $[M+H]^+$ 587.4; $[M-H]^-$ 585.2.

##### *tert*-Butyl (*S*)-3-((2-nitro-6-(((*S*)-1-(4-(trifluoromethyl)phenyl)ethyl)carbamoyl)phenyl)amino)pyrrolidine-1-carboxylate:

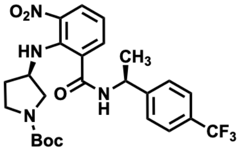


**Synthesized using General Experimental Procedure for SNAr reaction (A),** orange sticky solid (212 mg, 96%). Used as crude in next step.

**$^{1}H$ NMR (400 MHz, $CDCl_3$):** δ 8.17 (d, $J$ = 8.4, 1H), 7.80 (d, $J$ = 7.4, 1H), 7.64 (d, $J$ = 8.0 Hz, 2H), 7.50 (d, $J$ = 8.0 Hz, 2H), 7.15 (s, 1H), 6.97 (t, $J$ = 8.0 Hz, 1H), 5.37 (m, 1H), 3.90 (s, 2H), 3.49 – 3.23 (m, 2H), 1.81 (s, 1H), 1.62 (d, $J$ = 6.9 Hz, 3H), 1.44 (s, 9H), 1.34 – 1.21 (m, 2H).

**$^{19}F$ NMR (376 MHz, $CDCl_3$):** δ -62.57 (3F).

**LRMS-ESI (m/z):** $[M+H]^+$ 523.10; $[M-H]^-$ 521.20.

##### Methyl (*R*)-3-(2-(isoquinolin-4-yl)-7-(((*S*)-1-(4-(trifluoromethyl)phenyl)ethyl)carbamoyl)-1*H*-benzo[*d*]imidazol-1-yl)pyrrolidine-1-carboxylate:

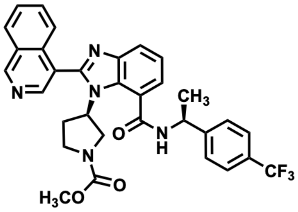


MWAC-3071

**General Experimental Procedure for Reduction, Cyclization to form Benzimidazole Followed by Carbamate Formation (D),** white powder (11.0 mg, 25%).

**$^{1}H$ NMR (400 MHz, DMSO- $d_6$):** δ 9.50 (s, 1H), 9.41 (t, $J$ = 6.9 Hz, 1H), 8.70 (s, 1H), 8.32 – 8.23 (m, 1H), 7.87 (dd, $J$ = 7.0, 2.1 Hz, 1H), 7.84 – 7.75 (m, 2H), 7.72 – 7.64 (m, 4H), 7.47 – 7.38 (m, 3H), 5.18 (m 1H), 5.02 – 4.94 (m, 1H), 3.40 (s, 3H), 3.29 (s, 2H), 2.80 – 2.67 (m, 2H), 2.17 (s, 1H), 2.05 – 1.93 (m, 1H), 1.49 (d, $J$ = 7.1 Hz, 3H).

**$^{13}C$ NMR (126 MHz, DMSO- $d_6$):** δ 167.9, 154.8, 154.0, 150.4, 149.8, 144.4, 144.1, 134.7, 132.4, 131.4, 128.7, 128.6, 128.0, 127.3, 126.0, 125.7, 124.3, 123.7, 123.6, 123.3, 122.4, 121.8, 56.5, 55.6, 55.3, 52.2, 52.1, 49.3, 44.4, 43.8, 22.3, 22.1.

**$^{19}F$ NMR (376 MHz, DMSO- $d_6$):** δ-60.93 (s,3F).

**LRMS-ESI (*m/z*):** $[M+H]^+$ 588.05; $[M-H]^-$ 586.20.

##### 2-(Isoquinolin-4-yl)-1-((*R*)-1-(methylcarbamoyl)pyrrolidin-3-yl)-*N*-((*S*)-1-(4-(trifluoromethyl)phenyl)ethyl)-1*H*-benzo[*d*]imidazole-7-carboxamide:

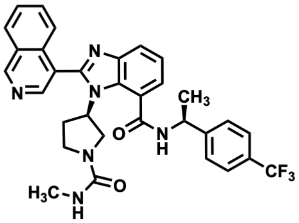


**MWAC-3070**

**General Experimental Procedure for Reduction, Cyclization to form Benzimidazole Followed by Urea Formation (E),** white powder (28.0 mg, 51%).

**$^{1}H$ NMR (400 MHz, DMSO- $d_6$):** δ 9.51 (s, 1H), 9.38 (d, $J$ = 7.6 Hz, 1H), 8.68 (s, 1H), 8.32 – 8.23 (m, 1H), 7.87 (dd, $J$ = 6.2, 3.0 Hz, 1H), 7.80 (td, $J$ = 7.3, 1.5 Hz, 2H), 7.70 (d, $J$ = 8.3 Hz, 2H), 7.64 (d, $J$ = 8.2 Hz, 2H), 7.44 (dt, $J$ = 9.1, 1.6 Hz, 1H), 7.42 – 7.39 (m, 2H), 5.76 (d, $J$ = 4.7 Hz, 1H), 5.18 (p, $J$ = 7.1 Hz, 1H), 5.05 (p, $J$ = 8.4 Hz, 1H), 3.46 (t, $J$ = 9.6 Hz, 2H), 2.81 (d, $J$ = 9.0 Hz, 1H), 2.76 – 270 (m, 1H), 2.43 (d, $J$ = 4.3 Hz, 3H), 2.15 (s, 1H), 2.03 – 1.94 (m, 1H), 1.48 (d, $J$ = 7.0 Hz, 3H).

**$^{13}C$ NMR (126 MHz, DMSO- $d_6$):** δ 167.9, 156.7, 154.8, 150.6, 149.7, 144.3, 144.1, 134.7, 132.4, 131.5, 128.7, 128.6, 128.1, 127.2, 126.1, 125.8, 125.7, 125.7, 124.3, 123.9, 123.8, 123.6, 123.4, 122.4, 121.7, 55.9, 49.2, 49.0, 43.7, 30.3, 27.1, 22.3.

**$^{19}F$ NMR (376 MHz, DMSO- $d_6$):** δ-60.83 (s,3H).

**LRMS-ESI (*m/z*):** $[M+H]^+$ 587.2; $[M-H]^-$ 585.3.

##### *tert*-Butyl (*S*)-4-((2-nitro-6-((1-(4-(trifluoromethyl)phenyl)ethyl)carbamoyl)phenyl)amino)piperidine-1-carboxylate:

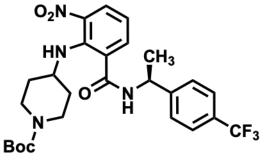


**Synthesized using General Experimental Procedure for SNAr Reaction (A),** orange sticky solid (305 mg, 99%). Used as crude next step.

**$^{1}H$ NMR (400 MHz, $CDCl_3$):** δ 8.13 (d, $J$ = 7.6, 1H), 7.93 (d, $J$ = 7.6, 1H), 7.64 (d, $J$ = 8.1 Hz, 2H), 7.54 (dd, $J$ = 13.3, 7.9 Hz, 3H), 7.02 (t, $J$ = 8.3, 7.6 Hz, 1H), 5.40 (m, 1H), 4.10 – 3.74 (m, 2H), 3.13 (m, 1H), 2.59 (m, 1H) 2.48 – 2.32 (m, 1H), 1.75 (m, 1H), 1.55 (d, $J$ = 7.0 Hz, 3H) 1.42 (s, 9H), 1.25 – 1.13 (m, 4H).

**$^{19}F$ NMR (376 MHz, $CDCl_3$):** δ -62.58 (3F).

**LRMS-ESI (*m/z*):** $[M+H]^+$ 537.20; $[M-H]^-$ 535.19.

**Methyl (*S*)-4-(2-(isoquinolin-4-yl)-7-((1-(4-(trifluoromethyl)phenyl)ethyl)carbamoyl)-1*H*-benzo[*d*]imidazol-1-yl)piperidine-1-carboxylate:**

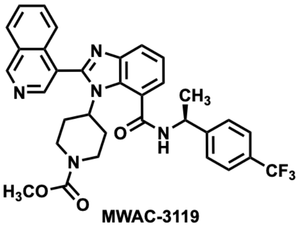


**MWAC-3119**

**General Experimental Procedure for Reduction, Cyclization to form Benzimidazole Followed by Carbamate Formation (D),** white powder (6.0 mg, 14%).

**$^{1}H$ NMR (400 MHz, DMSO-$d_6$):** δ 9.51 (s, 1H), 9.48 (d, *J* = 7.8 Hz, 1H), 8.65 (s, 1H), 8.31 – 8.24 (m, 1H), 7.85 (dd, *J* = 7.8, 1.3 Hz, 1H), 7.79 (m, 2H), 7.73 – 7.67 (m, 4H), 7.48 – 7.35 (m, 3H), 5.23 (m, 1H), 4.34 (s, 1H), 3.67 (s, 2H), 3.38 (s, 3H), 2.36 – 1.66 (m, 4H), 1.51 (d, *J* = 7.1 Hz, 4H), 1.40 – 1.27 (m, 1H).

**$^{13}C$ NMR (126 MHz, DMSO-$d_6$):** δ 167.3, 154.5, 154.3, 149.5, 144.0, 143.2, 134.3, 131.9, 128.2, 128.2, 127.5, 127.0, 125.4, 125.4, 124.2, 123.2, 122.8, 121.7, 121.2, 111.1, 77.5, 55.7, 52.1, 48.9, 43.7, 43.3, 42.2, 29.0, 22.3.

**$^{19}F$ NMR (376 MHz, DMSO-$d_6$):** δ -61.04 (s, 3F).

**LRMS-ESI (*m/z*):** $[M+H]^{+}$ 602.25; $[M-H]^{-}$ 600.30

**(*S*)-2-(Isoquinolin-4-yl)-1-(1-(methylcarbamoyl)piperidin-4-yl)-*N*-(1-(4-(trifluoromethyl)phenyl)ethyl)-1*H*-benzo[*d*]imidazole-7-carboxamide:**

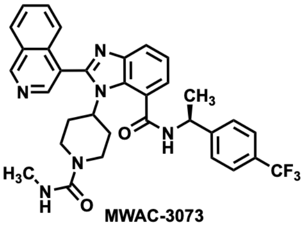


**MWAC-3073**

**General Experimental Procedure for Reduction, Cyclization to form Benzimidazole Followed by Urea Formation (E),** white powder (25.0 mg, 84%).

**$^{1}H$ NMR (400 MHz, DMSO-$d_6$):** δ 9.51 (s, 1H), 9.45 (d, *J* = 7.8 Hz, 1H), 8.65 (s, 1H), 8.32 – 8.23 (m, 1H), 7.84 (dd, *J* = 7.6, 1.6 Hz, 1H), 7.82 – 7.73 (m, 2H), 7.73 – 7.65 (m, 4H), 7.45 – 7.34 (m, 3H), 6.11 (m, 1H), 5.25 (m, 1H), 4.40 (s, 1H), 3.68 (s, 1H), 3.38 (s, 3H), 2.36 (d, *J* = 4.0 Hz, 3H), 2.17 – 1.57 (m, 4H), 1.50 (d, *J* = 7.0 Hz, 3H).

**$^{13}C$ NMR (126 MHz, DMSO-$d_6$):** δ 167.7, 157.7, 154.7, 150.0, 144.4, 143.6, 134.9, 132.3, 131.8, 128.6, 128.2, 128.0, 127.9, 127.4, 126.0, 125.9, 125.8, 125.8, 125.0, 124.8, 123.5, 123.3, 123.3, 122.2, 121.5, 56.7, 49.2, 43.9, 43.8, 27.3, 22.8.

**$^{19}F$ NMR (376 MHz, DMSO-$d_6$):** δ -60.91 (s,3H).

**LRMS-ESI (*m/z*):** $[M+H]^{+}$ 601.2; $[M-H]^{-}$ 599.20.

### 4. Structure-activity Relationships for Benzimidazole 7-Carboxamide (East Side) Derivatives:

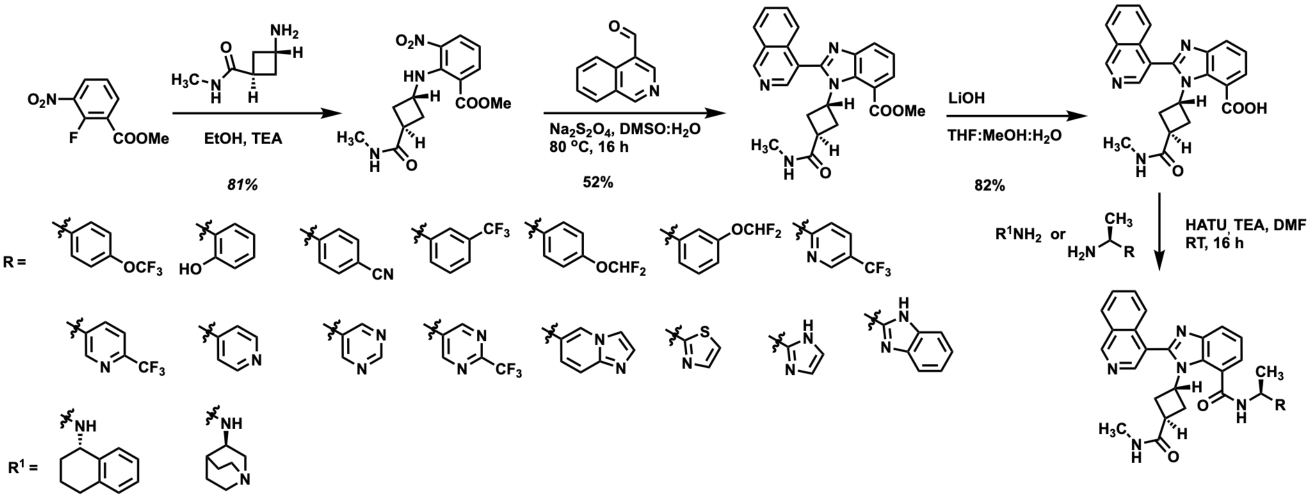


***Scheme 2a. Synthesis of benzimidazole 7-carboxamide derivatives (east side)***

#### Methyl-2-(((1*r*,3*r*)-3-(methylcarbamoyl)cyclobutyl)amino)-3-nitrobenzoate:

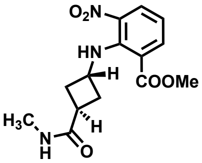


**Synthesized using General Experimental Procedure for SNAr Reaction (A),** yellow solid (1.25 g, 81%).

**$^1H$ NMR (400 MHz, $CDCl_3$):** δ 8.70 (d, *J* = 6.4 Hz, 1H), 8.21 – 7.95 (m, 1H), 7.95 – 7.86 (m, 1H), 6.65 (t, *J* = 8.0 Hz, 1H), 5.60 (s, 1H), 4.09 – 3.92 (m, 1H), 3.91 (s, 3H), 2.95 – 2.83 (m, 1H), 2.79 (d, *J* = 4.8 Hz, 3H), 2.72 – 2.61 (m, 2H), 2.23 – 2.11 (m, 2H).

**LRMS-ESI (*m/z*):** $[M+H]^+$ 308.05.

#### Methyl-2-(isoquinolin-4-yl)-1-((1*r*,3*r*)-3-(methylcarbamoyl)cyclobutyl)-1*H*-benzo[*d*]imidazole-7-carboxylate:

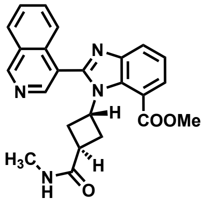


**Synthesized using General Experimental Procedure for Reduction and Cyclization to form Benzimidazole (B),** white solid (876 mg, 52%).

**$^1H$ NMR (400 MHz, $CDCl_3$):** δ 9.25 (s, 1H), 8.68 (s, 1H), 8.20 – 8.13 (m, 1H), 8.03 – 7.92 (m, 2H), 7.81 – 7.70 (m, 2H), 7.68 – 7.60 (m, 1H), 7.33 (t, *J* = 7.8 Hz, 1H), 5.74 (d, *J* = 4.6 Hz, 1H), 5.49 (q, *J* = 8.3 Hz, 1H), 4.04 (s, 3H), 2.62 (d, *J* = 4.8 Hz, 3H), 2.33 (t, *J* = 9.3 Hz, 1H), 2.12 – 1.84 (m, 4H).

**LRMS-ESI (*m/z*):** $[M+H]^+$ 415.50.

### General Experimental Procedure for Hydrolysis of Methyl Ester to Acid (F).

#### 2-(isoquinolin-4-yl)-1-((1*r*,3*r*)-3-(methylcarbamoyl)cyclobutyl)-1*H*-benzo[*d*]imidazole-7-carboxylic acid:

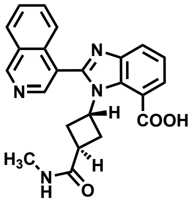


A solution of lithium hydroxide monohydrate (142 mg, 3.38 mmol) in water (5.6 mL) was added to a solution of methyl-2-(isoquinolin-4-yl)-1-((1*r*,3*r*)-3-(methylcarbamoyl)cyclobutyl)-1*H*-benzo[*d*]imidazole-7-carboxylate (700 mg, 1.69 mmol) in a 3:1:1 mixture of THF:MeOH:$H_2O$ (22.4 mL). The mixture was vigorously stirred at room temperature for 48h. The mixture was partially evaporated *in vacuo*, and the residue diluted with water. The pH was adjusted to 3-4 using a 2M aqueous HCl solution and the mixture was extracted with a 10% solution of MeOH in DCM (5 X 50 mL). The combined organic layers were dried over $Na_2SO_4$ and evaporated *in vacuo* to afford 2-(isoquinolin-4-yl)-1-((1*r*,3*r*)-3-(methylcarbamoyl)cyclobutyl)-1*H*-benzo[*d*]imidazole-7-carboxylic acid (556 mg, 82%) as a white solid.

**$^1H$ NMR (400 MHz, DMSO-$d_6$):** δ 13.37 (s, 1H), 9.50 (s, 1H), 8.73 (s, 1H), 8.30 (d, *J* = 8.1 Hz, 1H), 8.18 (d, *J* = 8.5 Hz, 1H), 7.99 (dd, *J* = 8.0, 1.1 Hz, 1H), 7.97 – 7.91 (m, 1H), 7.87 – 7.78 (m, 1H), 7.70 (dd, *J* = 7.5, 1.1 Hz, 1H), 7.54 (q, *J* = 4.2 Hz, 1H), 7.38 (t, *J* = 7.8 Hz, 1H), 5.37 (p, *J* = 8.1 Hz, 1H), 2.47 (d, *J* = 4.6 Hz, 3H), 2.45 – 2.41 (m, 1H), 2.14 – 1.79 (m, 4H).

**LRMS-ESI (*m/z*):** $[M+H]^+$ 401.25; $[M-H^-]^-$ 399.18.

#### 2-(isoquinolin-4-yl)-1-((1*r*,3*S*)-3-(methylcarbamoyl)cyclobutyl)-*N*-((*S*)-1-(4-(trifluoromethoxy)phenyl)ethyl)-1*H*-benzo[*d*]imidazole-7-carboxamide:

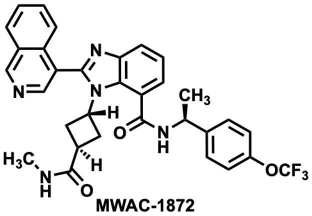


**MWAC-1872**

**Synthesized using General Experimental Procedure for Amide Coupling (C),** white powder (62.0 mg, 51%).

**$^1H$ NMR (500 MHz, DMSO- $d_6$):** δ 9.50 (s, 1H), 9.12 (s, 1H), 8.73 (s, 1H), 8.30 (d, *J* = 8.2 Hz, 1H), 8.16 (d, *J* = 8.5 Hz, 1H), 7.93 – 7.87 (m, 2H), 7.85 – 7.79 (m, 1H), 7.55 (d, *J* = 8.2 Hz, 2H), 7.53 – 7.47 (m, 1H), 7.45 (d, *J* = 7.3 Hz, 1H), 7.38 – 7.31 (m, 3H), 5.31 – 5.14 (m, 3H), 2.47 (d, *J* = 4.5 Hz, 3H), 2.45 – 2.39 (m, 1H), 2.04 (s, 3H), 1.57 (d, *J* = 7.1 Hz, 3H).

**$^{13}C$ NMR (126 MHz, DMSO- $d_6$):** δ 173.8, 168.7, 166.6, 154.1, 147.1, 144.2, 144.1, 131.9, 128.3, 128.2, 128.0 (3C), 124.3, 123.2, 121.7, 121.6, 120.9 (2C), 51.3, 48.2, 32.4, 25.5 (2C), 21.9.

**$^{19}F$ NMR (376 MHz, DMSO-$d_6$):** δ -56.81, -122.70.

**HRMS (ESI-TOF) m/z:** $[M+H]^+$ calc'd for $C_{32}H_{29}F_3N_5O_3$ 588.2217. found: 588.2203.

##### *N*-((*S*)-1-(4-cyanophenyl)ethyl)-2-(isoquinolin-4-yl)-1-((1*r*,3*S*)-3-(methylcarbamoyl)cyclobutyl)-1*H*-benzo[*d*]imidazole-7-carboxamide:

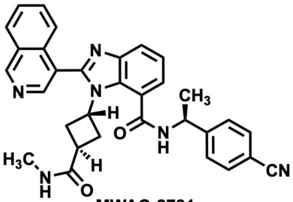



MWAC-2781

**Synthesized using General Experimental Procedure for Amide Coupling (C),** white powder (126 mg, 50%).

**$^{1}H$ NMR (500 MHz, DMSO- $d_6$):** δ 9.52 (s, 1H), 9.21 (d, *J* = 7.9 Hz, 1H), 8.73 (s, 1H), 8.31 (d, *J* = 8.2 Hz, 1H), 8.15 (d, *J* = 8.4 Hz, 1H), 7.95 – 7.88 (m, 2H), 7.86 – 7.79 (m, 3H), 7.62 (d, *J* = 7.9 Hz, 2H), 7.52 – 7.46 (m, 2H), 7.38 (t, *J* = 7.7 Hz, 1H), 5.22 (p, *J* = 6.9 Hz, 2H), 2.47 (d, *J* = 4.5 Hz, 3H), 2.44 – 2.36 (m, 1H), 2.01 – 1.97 (m, 4H), 1.57 (d, *J* = 7.1 Hz, 3H).

**$^{13}C$ NMR (126 MHz, DMSO- $d_6$):** δ 174.2, 167.1, 154.6, 151.0, 150.9, 144.5, 144.4, 132.9 (3C), 132.6, 128.9, 128.7, 127.7 (3C), 124.8, 123.9, 123.6, 122.2, 122.2, 119.4, 110.0, 51.9, 49.3, 32.9, 26.0 (2C), 22.2 (2C).

**HRMS (ESI-TOF) m/z:** $[M+H]^+$ calc′d for $C_{32}H_{29}N_6O_2$ 529.2347 found: 529.2336.

##### *N*-((*S*)-1-(2-Hydroxyphenyl)ethyl)-2-(isoquinolin-4-yl)-1-((1*r*,3*S*)-3-(methylcarbamoyl)cyclobutyl)-1*H*-benzo[*d*]imidazole-7-carboxamide

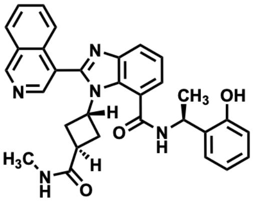



MWAC-2488

**Synthesized using General Experimental Procedure for Amide Coupling (C),** white powder (57.0 mg, 45%).

**$^{1}H$ NMR (500 MHz, $CDCl_3$):** δ 9.33 (s, 1H), 8.71 (s, 1H), 8.07 (d, *J* = 8.1 Hz, 1H), 7.98 (s, 1H), 7.90 (d, *J* = 8.0 Hz, 1H), 7.76 (t, *J* = 7.6 Hz, 1H), 7.70 (t, *J* = 7.5 Hz, 1H), 7.44 (d, *J* = 7.4 Hz, 1H), 7.37 – 7.27 (m, 2H), 7.16 – 7.13 (m, 1H), 6.96 – 6.82 (m, 2H), 6.62 (s, 1H), 5.70 (s, 2H), 5.45 (s, 1H), 2.74 (d, *J* = 4.7 Hz, 3H), 2.34 – 2.26 (m, 3H), 2.05 (s, 2H), 1.75 (d, *J* = 7.0 Hz, 3H), 0.86 (dt, *J* = 19.0, 6.4 Hz, 1H).

**$^{13}C$ NMR (126 MHz, $CDCl_3$):** δ 174.9, 168.0, 155.0 (2C), 154.2, 154.1, 150.9, 144.0, 134.3, 132.4, 132.1, 129.1 (3C), 128.3, 128.3, 128.3, 123.7, 123.4, 122.8, 122.4, 122.2, 120.1, 117.0, 51.0, 33.6, 29.7, 26.6 (2C), 19.7, 14.1.

**HRMS (ESI-TOF) m/z:** $[M+H]^+$ calc′d for $C_{31}H_{30}N_5O_3$ 520.2344. found: 520.2323.

##### 2-(Isoquinolin-4-yl)-1-((1*r*,3*S*)-3-(methylcarbamoyl)cyclobutyl)-*N*-((*S*)-1-(3-(trifluoromethyl)phenyl)ethyl)-1*H*-benzo[*d*]imidazole-7-carboxamide:

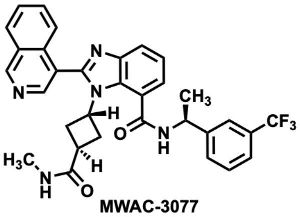



MWAC-3077

**Synthesized using General Experimental Procedure for Amide Coupling (C),** white powder (40.0 mg, 93%).

**$^{1}H$ NMR (400 MHz, DMSO-$d_6$):** δ 9.50 (s, 1H), 9.19 (d, *J* = 7.9 Hz, 1H), 8.73 (s, 1H), 8.30 (d, *J* = 8.1 Hz, 1H), 8.16 (d, *J* = 8.4 Hz, 1H), 7.94 – 7.86 (m, 2H), 7.82 (t, *J* = 7.5 Hz, 1H), 7.78 – 7.70 (m, 2H), 7.65 – 7.55 (m, 2H), 7.53 – 7.41 (m, 2H), 7.37 (t, *J* = 7.7 Hz, 1H), 5.32 – 5.20 (m, 2H), 2.47 (d, *J* = 4.5 Hz, 3H), 2.44 – 2.38 (m, 1H), 2.20 – 1.79 (m, 4H), 1.60 (d, *J* = 7.0 Hz, 3H).

**$^{13}C$ NMR (126 MHz, DMSO-$d_6$):** δ 174.2, 167.1, 154.6, 151.1, 146.6, 144.6, 144.6, 133.6, 132.4, 130.9, 129.9, 129.7, 129.3, 129.0, 128.7, 128.6, 128.1, 126.1, 124.8, 124.0, 123.9, 123.6, 123.4, 123.0, 122.2, 122.1, 51.8, 49.1, 40.6, 32.9, 25.9, 22.4.

**$^{19}F$ NMR (376 MHz, DMSO-$d_6$):** δ -60.95 (3F).

**LRMS-ESI (*m/z*):** $[M+H]^+$ 572.52; $[M-H^-]^-$ 570.16.

##### *N*-((*S*)-1-(4-(Difluoromethoxy)phenyl)ethyl)-2-(isoquinolin-4-yl)-1-((1*r*,3*S*)-3-(methylcarbamoyl)cyclobutyl)-1*H*-benzo[*d*]imidazole-7-carboxamide:

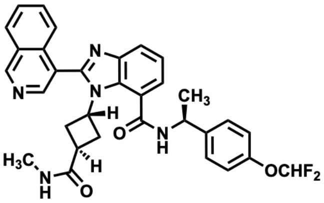


MWAC-3078

**Synthesized using General Experimental Procedure for Amide Coupling (C),** white powder (51.0 mg, 90%).

**$^{1}H$ NMR (400 MHz, DMSO-$d_6$):** δ 9.50 (s, 1H), 9.08 (d, *J* = 7.5 Hz, 1H), 8.73 (s, 1H), 8.30 (dd, *J* = 8.0, 1.3 Hz, 1H), 8.16 (d, *J* = 8.5 Hz, 1H), 7.95 – 7.86 (m, 2H), 7.82 (dd, *J* = 8.1, 6.9 Hz, 1H), 7.53 – 7.43 (m, 4H), 7.39 – 7.31 (m, 1H), 7.22 – 7.11 (m, 3H), 5.28 – 5.12 (m, 2H), 2.47 (d, *J* = 4.6 Hz, 3H), 2.44 – 2.38 (m, 1H), 2.18 – 1.76 (m, 4H), 1.56 (d, *J* = 7.0 Hz, 3H).

**$^{19}F$ NMR (376 MHz, DMSO-$d_6$):** δ -81.53 (2F).

**$^{13}C$ NMR (126 MHz, DMSO-$d_6$):** δ 173.7, 166.5, 154.1, 150.5, 149.6, 144.1, 142.5, 141.7, 136.6, 133.1, 131.9, 128.2, 128.1, 127.7, 124.3, 123.3, 121.6, 119.0, 118.7, 118.4, 116.4, 113.9, 96.3, 95.0, 51.3, 49.6, 48.1, 32.4, 25.4, 21.9.

**LRMS-ESI (*m/z*):** $[M+H]^+$ 570.35; $[M-H^-]^-$ 568.20.

##### *N*-((*S*)-1-(3-(Difluoromethoxy)phenyl)ethyl)-2-(isoquinolin-4-yl)-1-((1*r*,3*S*)-3-(methylcarbamoyl)cyclobutyl)-1*H*-benzo[*d*]imidazole-7-carboxamide:

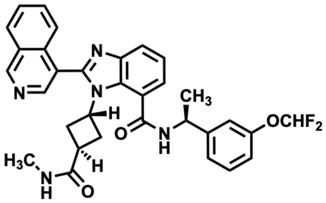


MWAC-3079

**Synthesized using General Experimental Procedure for Amide Coupling (C),** white powder (32.0 mg, 75%).

**$^{1}H$ NMR (400 MHz, DMSO-$d_6$):** δ 9.50 (s, 1H), 9.12 (d, *J* = 7.9 Hz, 1H), 8.73 (s, 1H), 8.29 (d, *J* = 8.3 Hz, 1H), 8.20 – 8.13 (m, 1H), 7.97 – 7.85 (m, 2H), 7.82 (d, *J* = 8.1 Hz, 1H), 7.49 (q, *J* = 4.5 Hz, 1H), 7.46 – 7.31 (m, 4H), 7.31 – 7.18 (m, 2H), 7.09 – 7.02 (m, 1H), 5.28 – 5.12 (m, 2H), 2.47 (d, *J* = 4.6 Hz, 3H), 2.45 – 2.38 (m, 1H), 2.19 – 1.74 (m, 4H), 1.57 (d, *J* = 7.0 Hz, 3H).

**$^{13}C$ NMR (126 MHz, DMSO-$d_6$):** δ 173.81, 166.59, 154.14, 151.11, 151.08, 151.05, 150.58, 147.24, 144.18, 133.16, 131.94, 129.96, 128.28, 128.17, 127.70, 124.33, 123.26, 122.99, 121.64, 121.61, 118.99, 116.85, 116.51, 116.43, 113.88, 51.36, 48.56, 32.43, 25.51, 21.96.

**$^{19}F$ NMR (376 MHz, DMSO-$d_6$):** δ -81.43 (2F).

**LRMS-ESI (*m/z*):** $[M+H]^+$ 570.35; $[M-H^-]^-$ 568.20.

**2-(Isoquinolin-4-yl)-1-((1*r*,3*S*)-3-(methylcarbamoyl)cyclobutyl)-*N*-((*S*)-1-(5-(trifluoromethyl)pyridin-2-yl)ethyl)-1*H*-benzo[*d*]imidazole-7-carboxamide:**

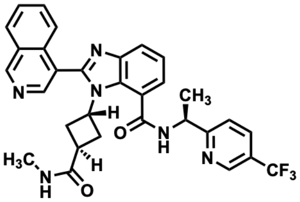


MWAC-3123

**Synthesized using General Experimental Procedure for Amide Coupling (C),** white powder (8.50 mg, 20%).

**$^{1}H$ NMR (400 MHz, DMSO-$d_6$):** δ 9.50 (s, 1H), 9.27 (d, *J* = 7.4 Hz, 1H), 8.93 (s, 1H), 8.74 (s, 1H), 8.30 (d, *J* = 8.2 Hz, 1H), 8.25 – 8.14 (m, 2H), 7.96 – 7.86 (m, 2H), 7.82 (t, *J* = 8.1 Hz, 1H), 7.69 (d, *J* = 8.3 Hz, 1H), 7.56 – 7.47 (m, 2H), 7.37 (t, *J* = 7.7 Hz, 1H), 5.34 – 5.22 (m, 2H), 2.46 (d, *J* = 4.6 Hz, 3H), 2.44 – 2.37 (m, 1H), 2.20 – 1.74 (m, 4H), 1.62 (d, *J* = 7.1 Hz, 3H).

**$^{13}C$ NMR (126 MHz, DMSO-$d_6$):** δ 174.2, 168.0, 167.5, 154.6, 151.0, 146.1, 146.1, 144.7, 144.6, 134.8, 134.8, 133.6, 132.4, 128.7, 128.6, 128.1, 125.7, 124.8, 124.1, 123.9, 123.8, 123.4, 123.0, 122.2, 122.0, 121.0, 51.8, 51.3, 32.9, 25.9, 20.8.

**$^{19}F$ NMR (376 MHz, DMSO-$d_6$):** δ -60.67 (3F).

**LRMS-ESI (*m/z*):** $[M+H]^{+}$ 573.35; $[M-H^{-}]^{-}$ 571.15.

**2-(Isoquinolin-4-yl)-1-((1*r*,3*S*)-3-(methylcarbamoyl)cyclobutyl)-*N*-((*S*)-1-(6-(trifluoromethyl)pyridin-3-yl)ethyl)-1*H*-benzo[*d*]imidazole-7-carboxamide:**

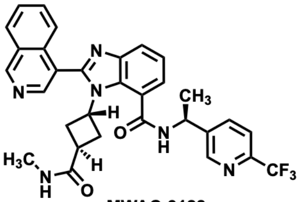


MWAC-3128

**Synthesized using General Experimental Procedure for Amide Coupling (C),** white powder (28.0 mg, 65%).

**$^{1}H$ NMR (400 MHz, DMSO-$d_6$):** δ 9.51 (s, 1H), 9.28 (d, *J* = 7.0 Hz, 1H), 8.85 (s, 1H), 8.73 (s, 1H), 8.30 (d, *J* = 8.1 Hz, 1H), 8.12 (d, *J* = 7.7 Hz, 2H), 7.99 – 7.86 (m, 3H), 7.82 (t, *J* = 7.4 Hz, 1H), 7.54 – 7.45 (m, 2H), 7.37 (t, *J* = 7.7 Hz, 1H), 5.37 – 5.21 (m, 2H), 2.47 (d, *J* = 4.4 Hz, 3H), 2.43 (s, 1H), 2.26 – 1.73 (m, 4H), 1.64 (d, *J* = 6.7 Hz, 3H).

**$^{13}C$ NMR (126 MHz, DMSO-$d_6$):** δ 173.8, 166.8, 154.1, 150.6, 148.5, 145.1, 144.8, 144.2, 143.9, 143.9, 135.7, 131.9, 128.3, 128.1, 125.8, 124.3, 123.4, 123.1, 122.8, 121.8, 121.6, 120.6, 120.6, 120.6, 120.4, 51.4, 46.9, 40.1, 32.4, 25.4, 21.5.

**$^{19}F$ NMR (376 MHz, DMSO-$d_6$):** δ -66.20 (3F).

**LRMS-ESI (*m/z*):** $[M+H]^{+}$ 573.40; $[M-H^{-}]^{-}$ 571.20.

**2-(Isoquinolin-4-yl)-1-((1*r*,3*S*)-3-(methylcarbamoyl)cyclobutyl)-*N*-((*S*)-1-(pyridin-4-yl)ethyl)-1*H*-benzo[*d*]imidazole-7-carboxamide:**

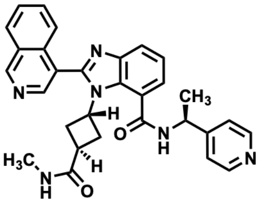


**MWAC-3129**

**Synthesized using General Experimental Procedure for Amide Coupling (C),** white powder (20.0 mg, 53%).

**$^{1}H$ NMR (400 MHz, DMSO-$d_6$):** δ 9.51 (s, 1H), 9.23 (d, *J* = 7.6 Hz, 1H), 8.73 (s, 1H), 8.60 (d, *J* = 5.2 Hz, 2H), 8.30 (dd, *J* = 8.1, 1.3 Hz, 1H), 8.16 (d, *J* = 8.4 Hz, 1H), 7.91 (td, *J* = 7.7, 1.3 Hz, 2H), 7.82 (t, *J* = 8.1 Hz, 1H), 7.56 – 7.45 (m, 4H), 7.38 (t, *J* = 7.7 Hz, 1H), 5.28 – 5.13 (m, 2H), 2.47 (d, *J* = 4.6 Hz, 3H), 2.45 – 2.34 (m, 1H), 2.14 – 1.73 (m, 4H), 1.58 (d, *J* = 7.1 Hz, 3H).

**$^{13}C$ NMR (126 MHz, DMSO-$d_6$):** δ 174.2, 167.3, 155.6, 154.6, 151.0, 148.9, 144.6, 144.6, 133.6, 132.4, 128.7, 128.6, 128.1, 124.7, 123.8, 123.4, 122.3, 122.1, 55.3, 51.8, 48.7, 32.9, 26.0, 21.7.

**LRMS-ESI (*m/z*):** $[M+H]^{+}$ 505.40; $[M-H^{-}]^{-}$ 503.20.

**2-(Isoquinolin-4-yl)-1-((1*r*,3*S*)-3-(methylcarbamoyl)cyclobutyl)-*N*-((*S*)-1-(pyrimidin-5-yl)ethyl)-1*H*-benzo[*d*]imidazole-7-carboxamide:**

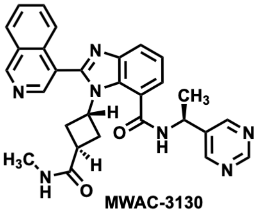


**MWAC-3130**

**Synthesized using General Experimental Procedure for Amide Coupling (C),** white powder (23.0 mg, 61%).

**$^{1}H$ NMR (400 MHz, DMSO-$d_6$):** δ 9.50 (s, 1H), 9.24 (d, *J* = 7.5 Hz, 1H), 9.10 (s, 1H), 8.88 (s, 2H), 8.72 (s, 1H), 8.30 (d, *J* = 8.1 Hz, 1H), 8.15 (d, *J* = 8.3 Hz, 1H), 7.95 – 7.86 (m, 2H), 7.82 (t, *J* = 7.5 Hz, 1H), 7.54 – 7.45 (m, 2H), 7.36 (t, *J* = 7.7 Hz, 1H), 5.29 – 5.17 (m, 2H), 2.48 (d, *J* = 4.6 Hz, 3H), 2.42 (t, *J* = 8.8 Hz, 1H), 2.16 – 1.77 (m, 4H), 1.64 (d, *J* = 7.0 Hz, 3H).

**$^{13}C$ NMR (126 MHz, DMSO-$d_6$):** δ 173.7, 166.8, 157.1, 155.2, 154.1, 150.6, 144.1, 137.3, 133.1, 131.9, 131.6, 128.2, 128.1, 127.6, 124.3, 124.2, 123.3, 123.2, 122.8, 121.8, 121.6, 51.3, 45.2, 40.1, 32.4, 25.5, 21.1.

**LRMS-ESI (*m/z*):** $[M+H]^{+}$ 506.30; $[M-H^{-}]^{-}$ 504.20.

**2-(Isoquinolin-4-yl)-1-((1*r*,3*S*)-3-(methylcarbamoyl)cyclobutyl)-*N*-((*S*)-1-(2-(trifluoromethyl)pyrimidin-5-yl)ethyl)-1*H*-benzo[*d*]imidazole-7-carboxamide:**

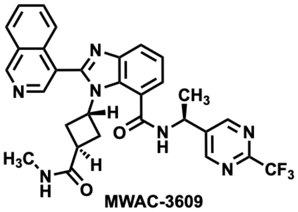


**MWAC-3609**

**Synthesized using General Experimental Procedure for Amide Coupling (C),** white powder (7.0 mg, 20%).

**$^{1}H$ NMR (400 MHz, DMSO-$d_6$):** δ 9.50 (s, 1H), 9.34 (d, *J* = 7.4 Hz, 1H), 9.15 (s, 2H), 8.72 (s, 1H), 8.30 (dd, *J* = 8.1, 1.3 Hz, 1H), 8.15 (d, *J* = 8.5 Hz, 1H), 7.95 – 7.90 (m, 2H), 7.82 (t, *J* = 8.1 Hz, 1H), 7.55 – 7.44 (m, 2H), 7.41 – 7.33 (m, 1H), 5.34 (p, *J* = 7.1 Hz, 1H), 5.27 – 5.18 (m, 1H), 2.46 (d, *J* = 4.6 Hz, 3H), 2.42 – 2.36 (m, 1H), 1.96 (s, 4H), 1.67 (d, *J* = 7.1 Hz, 3H).

**$^{13}C$ NMR (126 MHz, DMSO-$d_6$):** δ 173.7, 166.9, 156.7, 154.1, 153.9, 150.6, 144.1, 140.1, 133.2, 131.9, 131.6, 128.3, 128.1, 124.2, 123.9, 123.8, 123.5, 122.6, 121.9, 121.6, 121.0, 120.9, 54.9, 51.3, 45.2, 32.4, 25.4, 21.0.

**$^{19}F$ NMR (376 MHz, DMSO-$d_6$):** δ -68.79 (3F).

**LRMS-ESI (*m/z*):** $[M+H]^+$ 574.20; $[M-H^-]^-$ 572.20.

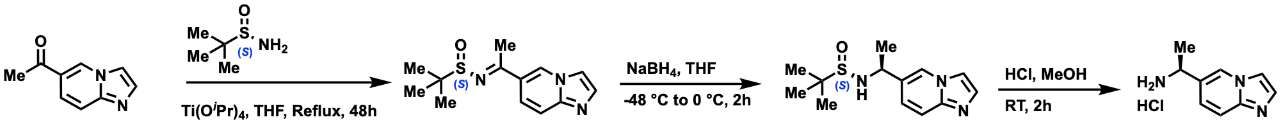


***Scheme 2b. Synthesis of chiral amine using Ellman chemistry***

#### Experimental Procedure for Ellman Imine Formation:[2]

##### (*S*)-*N*-(1-(Imidazo[1,2-a]pyridin-6-yl)ethylidene)-2-methylpropane-2-sulfinamide:

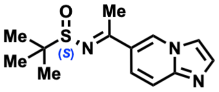


Titanium *tetra*-isopropoxide (1.86 mL, 6.30 mmol) was slowly added to a solution of 1-imidazo[1,2-a]pyridin-6-yl-ethanone (3.15 mmol) and (S)-(-)-2-methylpropane-2-sulfinamide (649 mg, 5.35 mmol) in anhydrous THF (10 mL). The mixture was heated to reflux 48h under Ar atm. After completion, the solvent was evaporated under vacuum and the crude material was purified by column chromatography using (Hex:EtOAc) to afford (*S*)-*N*-(1-(imidazo[1,2-a]pyridin-6-yl)ethylidene)-2-methylpropane-2-sulfinamide as brown solid (431 mg, 52%).

**$^1H$ NMR (400 MHz, $CDCl_3$):** δ 8.66 – 8.61 (m, 1H), 7.60 – 7.54 (m, 1H), 7.46 (d, $J$ = 1.2 Hz, 1H), 7.40 (d, $J$ = 9.6 Hz, 1H), 2.59 (s, 3H), 1.14 (s, 9H).

**LRMS-ESI (*m/z*):** $[M+H]^+$ 264.15.

#### Experimental Procedure for Stereoselective Imine Reduction:[2]

##### (*S*)-*N*-((*S*)-1-(Imidazo[1,2-a]pyridin-6-yl)ethyl)-2-methylpropane-2-sulfinamide:

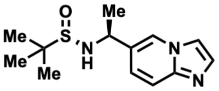


Sodium borohydride (93.4 mg, 2.46 mmol) was added in small portions to a solution of (*S*)-*N*-(1-(imidazo[1,2-a]pyridin-6-yl)ethylidene)-2-methylpropane-2-sulfinamide (431 mg, 1.64 mmol) in THF (0.1M) at -48°C under Ar atm. The mixture was stirred for 1h at -48°C then the temperature was gently raised to 0°C and stirred for another 2h until completion. The reaction was quenched with water (2 mL) and extracted with EtOAc (3 X 75 mL). The combined organic phases were washed with water (50 mL), dried over $Na_2SO_4$ and evaporated under vacuum. Purification by column chromatography using (Hex:EtOAc) to afford (*S*)-*N*-((*S*)-1-(imidazo[1,2-a]pyridin-6-yl)ethyl)-2-methylpropane-2-sulfinamide as white powder (232 mg, 53%).

**$^1H$ NMR (400 MHz, $CDCl_3$):** δ 8.10 (s, 1H), 7.55 – 7.40 (m, 3H), 7.09 (dd, $J$ = 9.5, 1.6 Hz, 1H), 4.45 (td, $J$ = 6.5, 3.1 Hz, 1H), 4.10-4.01 (bs, 1H), 1.51 – 1.39 (m, 3H), 1.15 (s, 9H).

**LRMS-ESI (*m/z*):** $[M+H]^+$ 266.20.

### Experimental Procedure for Sulfinamide Deprotection.[2]

#### (*S*)-1-(Imidazo[1,2-a]pyridin-6-yl)ethan-1-amine hydrochloride:

A 4M solution of HCl (830 mL, 3.33 mmol) in dioxane was slowly added (dropwise) to a solution of (*S*)-*N*-((*S*)-1-(imidazo[1,2-a]pyridin-6-yl)ethyl)-2-methylpropane-2-sulfinamide (88.3 mg, 0.333 mmol) in MeOH (0.1 M). The mixture was stirred under $N_2$ atm at room temperature for 2h and then evaporated to yield the crude product. The crude material was triturated in diethyl ether to afford (*S*)-1-(imidazo[1,2-a]pyridin-6-yl)ethan-1-amine hydrochloride as a white powder (22 mg, 33%).

**$^1H$ NMR (400 MHz, DMSO-$d_6$):** δ 8.90 (d, *J* = 14.8 Hz, 2H), 8.46 (s, 1H), 8.25 (d, *J* = 10.0 Hz, 1H), 7.40 (s, 1H), 7.27 (s, 1H), 7.14 (s, 1H), 4.67 – 4.61 (m, 1H), 1.63 (d, *J* = 6.8 Hz, 3H).

**LRMS-ESI (*m/z*):** $[M+H]^+$ 162.05.

#### *N*-((*S*)-1-(Imidazo[1,2-*a*]pyridin-6-yl)ethyl)-2-(isoquinolin-4-yl)-1-((1*r*,3*S*)-3-(methylcarbamoyl)cyclobutyl)-1*H*-benzo[*d*]imidazole-7-carboxamide:

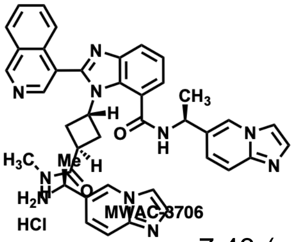


MWAC-3706

**Synthesized using General Experimental Procedure for Amide Coupling (C),** white powder (8.0 mg, 20%, *ee* = 99% determined by SFC).

**$^1H$ NMR (400 MHz, DMSO-$d_6$):** δ 9.50 (s, 1H), 9.11 (app d, *J* = 6.5 Hz, 1H), 8.73 (s, 1H), 8.58 (s, 1H), 8.30 (d, *J* = 8.0 Hz, 1H), 8.14 (d, *J* = 8.5 Hz, 1H), 7.95 (s, 1H), 7.93 – 7.85 (m, 2H), 7.81 (t, *J* = 7.1 Hz, 1H), 7.58 – 7.52 (m, 2H), 7.49 – 7.43 (m, 2H), 7.40 – 7.29 (m, 2H), 5.31 – 5.15 (m, 2H), 2.44 (d, *J* = 4.6 Hz, 3H), 2.41 – 2.38 (m, 1H), 2.18 – 1.82 (m, 4H), 1.63 (d, *J* = 6.9 Hz, 3H).

**$^{13}C$ NMR (126 MHz, DMSO-$d_6$):** δ 174.2, 167.1, 154.6, 151.0, 144.6, 144.6, 144.4, 133.7, 132.4, 130.1, 128.7, 128.6, 128.6, 128.1, 128.1, 124.7, 124.5, 124.3, 123.8, 123.6, 122.1, 122.0, 117.3, 113.7, 51.8, 46.9, 32.8, 25.9, 21.4.

**LRMS-ESI (*m/z*):** $[M+H]^+$ 544.20; $[M-H]^-$ 542.15.

#### 2-(Isoquinolin-4-yl)-1-((1*r*,3*S*)-3-(methylcarbamoyl)cyclobutyl)-*N*-((*S*)-1-(thiazol-2-yl)ethyl)-1*H*-benzo[*d*]imidazole-7-carboxamide:

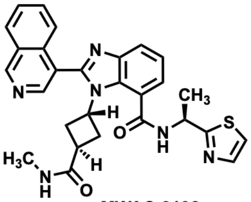


MWAC-3132

**Synthesized using General Experimental Procedure for Amide Coupling (C),** white powder (22.0 mg, 58%).

**$^1H$ NMR (400 MHz, DMSO-$d_6$):** δ 9.51 (s, 1H), 9.48 (s, 1H), 8.75 (s, 1H), 8.30 (d, *J* = 8.2 Hz, 1H), 8.20 (d, *J* = 8.4 Hz, 1H), 7.97 – 7.87 (m, 2H), 7.82 (d, *J* = 8.1 Hz, 2H), 7.77 (d, *J* = 3.3 Hz, 1H), 7.64 (d, *J* = 3.3 Hz, 1H), 7.52 (dd, *J* = 7.4, 1.2 Hz, 1H), 7.41 (t, *J* = 7.7 Hz, 1H), 5.48 (p, *J* = 7.1 Hz, 1H), 5.33 – 5.25 (m, 1H), 2.50 – 2.48 (m, 3H), 2.45 (s, 1H), 2.21 – 1.81 (m, 4H), 1.73 (d, *J* = 7.1 Hz, 3H).

**$^{13}C$ NMR (126 MHz, DMSO-$d_6$):** δ 174.5, 174.3, 167.5, 154.6, 151.0, 144.7, 144.6, 142.8, 133.6, 132.4, 132.1, 128.7, 128.6, 128.1, 124.8, 123.7, 123.2, 122.3, 122.1, 120.1, 55.3, 51.8, 47.9, 32.9, 26.0, 20.6.

**LRMS-ESI (*m/z*):** $[M+H]^+$ 511.25; $[M-H^-]^-$ 509.20.

##### *N*-((*S*)-1-(1*H*-Imidazol-2-yl)ethyl)-2-(isoquinolin-4-yl)-1-((1*r*,3*S*)-3-(methylcarbamoyl)cyclobutyl)-1*H*-benzo[*d*]imidazole-7-carboxamide:

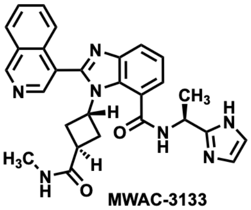

MWAC-3133

**Synthesized using General Experimental Procedure for Amide Coupling (C),** white powder (3.0 mg, 8%).

**$^1H$ NMR (400 MHz, DMSO-$d_6$):** δ 11.84 (s, 1H), 9.50 (s, 1H), 9.02 (s, 1H), 8.73 (s, 1H), 8.30 (dd, *J* = 8.1, 1.3 Hz, 1H), 8.16 (d, *J* = 8.4 Hz, 1H), 7.95 – 7.87 (m, 2H), 7.84 – 7.77 (m, 1H), 7.62 (app q, *J* = 4.6 Hz, 1H), 7.51 (dd, *J* = 7.5, 1.2 Hz, 1H), 7.34 (t, *J* = 7.7 Hz, 1H), 7.04 (s, 1H), 6.82 (s, 1H), 5.36 – 5.20 (m, 2H), 2.49 (d, *J* = 2.7 Hz, 3H), 2.44 (s, 1H), 2.18 – 1.85 (m, 4H), 1.61 (d, *J* = 7.0 Hz, 3H).

**$^{13}C$ NMR (126 MHz, DMSO-$d_6$):** δ 174.3, 172.0, 167.2, 154.5, 150.8, 149.1, 147.8, 144.7, 144.7, 144.5, 132.4, 128.7, 128.6, 128.1, 127.3, 124.8, 124.1, 123.6, 122.0, 121.9, 120.1, 51.7, 43.8, 32.9, 29.4, 26.0, 19.8.

**LRMS-ESI (*m/z*):** $[M+H]^+$ 494.15; $[M-H^-]^-$ 492.30.

##### *N*-((*S*)-1-(1*H*-Benzo[*d*]imidazol-2-yl)ethyl)-2-(isoquinolin-4-yl)-1-((1*r*,3S)-3-(methylcarbamoyl)cyclobutyl)-1*H*-benzo[*d*]imidazole-7-carboxamide:

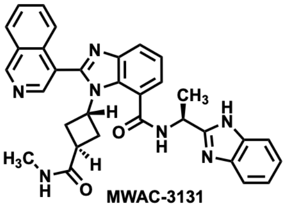

MWAC-3131

**Synthesized using General Experimental Procedure for Amide Coupling (C),** white powder (9.0 mg, 20%).

**$^1H$ NMR (400 MHz, DMSO-$d_6$):** δ 12.40 (s, 1H), 9.50 (d, *J* = 0.8 Hz, 1H), 9.25 (s, 1H), 8.75 (s, 1H), 8.29 (dd, *J* = 7.9, 1.5 Hz, 1H), 8.18 (s, 1H), 7.91 (dd, *J* = 8.0, 1.1 Hz, 1H), 7.87 (s, 1H), 7.81 (td, *J* = 7.5, 1.3 Hz, 1H), 7.59 (t, *J* = 6.8 Hz, 2H), 7.53 (d, *J* = 5.4 Hz, 2H), 7.37 (t, *J* = 7.7 Hz, 1H), 7.21 – 7.09 (m, 2H), 5.45 (p, *J* = 7.1 Hz, 1H), 5.33 (app p, *J* = 8.3 Hz, 1H), 2.49 (d, *J* = 2.7 Hz, 3H), 2.44 (s, 1H), 2.24 – 1.85 (m, 4H), 1.74 (d, *J* = 7.2 Hz, 3H).

**$^{13}C$ NMR (126 MHz, DMSO-$d_6$):** δ 174.4, 167.4, 156.2, 154.6, 150.9, 144.7, 144.5, 133.6, 132.4, 132.2, 128.7, 128.6, 128.1, 124.8, 124.2, 123.7, 123.4, 122.2, 122.0, 55.3, 51.7, 44.5, 33.0, 26.0, 19.6.

**LRMS-ESI (*m/z*):** $[M+H]^+$ 544.45; $[M-H^-]^-$ 542.20.

\

**2-(Isoquinolin-4-yl)-1-((1*r*,3*S*)-3-(methylcarbamoyl)cyclobutyl)-*N*-((*S*)-1,2,3,4-tetrahydronaphthalen-1-yl)-1*H*-benzo[*d*]imidazole-7-carboxamide:**

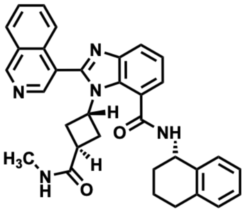


**MWAC-3126**

**Synthesized using General Experimental Procedure for Amide Coupling (C),** white powder (27.0 mg, 68%).

**$^1H$ NMR (400 MHz, DMSO-$d_6$):** δ 9.50 (s, 1H), 9.00 (s, 1H), 8.73 (s, 1H), 8.30 (d, $J$ = 8.2 Hz, 1H), 8.17 (d, $J$ = 8.4 Hz, 1H), 7.93 – 7.85 (m, 2H), 7.82 (t, $J$ = 7.5 Hz, 1H), 7.58 (d, $J$ = 4.5 Hz, 1H), 7.51 (d, $J$ = 7.3 Hz, 1H), 7.35 (t, $J$ = 7.7 Hz, 1H), 7.32 (s, 1H), 7.22 – 7.15 (m, 2H), 7.15 – 7.08 (m, 1H), 5.36 – 5.23 (m, 2H), 2.88 – 2.69 (m, 2H), 2.49 (d, $J$ = 1.7 Hz, 3H), 2.45 (s, 1H), 2.30 – 1.64 (m, 8H).

**$^{13}C$ NMR (126 MHz, DMSO-$d_6$):** δ 173.7, 166.9, 154.0, 150.4, 144.2, 144.1, 137.5, 137.2, 133.2, 131.9, 131.7, 128.8, 128.2, 128.1, 127.7, 126.7, 125.9, 124.4, 123.5, 123.3, 121.5, 121.4, 51.1, 48.6, 47.1, 32.4, 29.0, 28.8, 25.5, 20.0.

**LRMS-ESI ($m/z$):** $[M+H]^+$ 530.35; $[M-H^-]^-$ 528.15.

**2-(Isoquinolin-4-yl)-1-((1*r*,3*R*)-3-(methylcarbamoyl)cyclobutyl)-*N*-((*R*)-quinuclidin-3-yl)-1*H*-benzo[*d*]imidazole-7-carboxamide:**

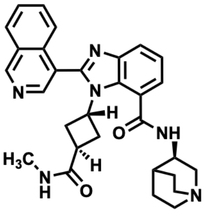


**MWAC-3127**

**Synthesized using General Experimental Procedure for Amide Coupling (C),** white powder (4.0 mg, 10%).

**$^1H$ NMR (400 MHz, DMSO-$d_6$):** δ 9.51 (s, 1H), 8.72 (d, $J$ = 6.3 Hz, 2H), 8.30 (d, $J$ = 8.7 Hz, 2H), 8.11 (s, 1H), 7.96 – 7.87 (m, 2H), 7.82 (t, $J$ = 8.1 Hz, 1H), 7.58 – 7.49 (m, 1H), 7.46 (dd, $J$ = 7.4, 1.2 Hz, 1H), 7.36 (t, $J$ = 7.7 Hz, 1H), 5.20 (p, $J$ = 8.2 Hz, 1H), 4.04 (d, $J$ = 8.0 Hz, 1H), 3.28 (t, $J$ = 11.4 Hz, 1H), 2.99 – 2.90 (m, 1H), 2.83 – 2.70 (m, 4H), 2.47 (d, $J$ = 4.6 Hz, 3H), 2.44 – 2.38 (m, 1H), 2.15 – 1.79 (m, 6H), 1.66 (td, $J$ = 8.2, 3.0 Hz, 2H), 1.42 (d, $J$ = 12.6 Hz, 1H).

**$^{13}C$ NMR (126 MHz, DMSO-$d_6$):** δ 173.6, 167.5, 164.6, 154.1, 150.4, 144.2, 144.1, 133.2, 131.9, 131.7, 128.2, 128.1, 127.6, 124.3, 123.5, 123.4, 121.5, 121.4, 53.3, 51.2, 46.9, 46.5, 46.1, 40.1, 32.4, 25.5, 25.3, 25.1, 19.6.

**LRMS-ESI ($m/z$):** $[M+H]^+$ 509.19; $[M-H^-]^-$ 507.23.

#### 5. Structure-activity Relationships for 2-Benzimidazole (West Side) Modifications:

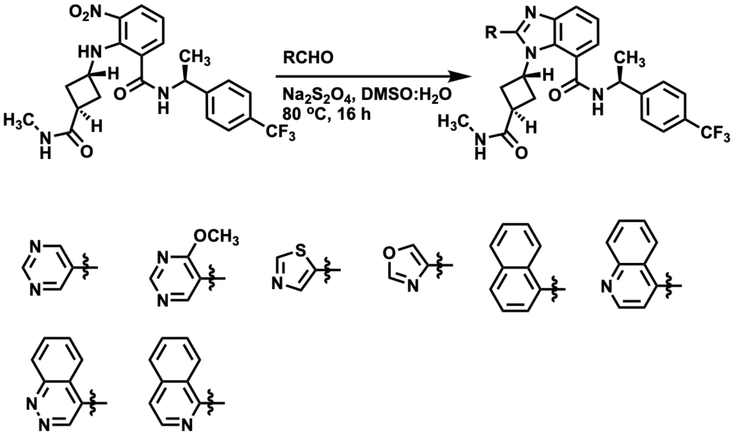


***Scheme 3a. Synthesis of benzimidazole 2-position modifications (west side)***

##### 1-((1*r*,3*S*)-3-(Methylcarbamoyl)cyclobutyl)-2-(pyrimidin-5-yl)-*N*-((*S*)-1-(4-(trifluoromethyl)phenyl)ethyl)-1*H*-benzo[*d*]imidazole-7-carboxamide:

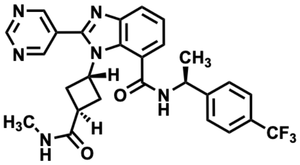


**MWAC-1870**

**Synthesized using General Experimental Procedure for Reduction and Cyclization to form Benzimidazole (B),** white powder (161 mg, 45%).

**$^{1}H$ NMR (500 MHz, DMSO-$d_6$):** δ 9.29 (s, 1H), 9.10 (s, 3H), 7.82 (d, $J$ = 8.0 Hz, 1H), 7.77 – 7.50 (m, 5H), 7.42 (d, $J$ = 7.4 Hz, 1H), 7.29 (t, $J$ = 7.7 Hz, 1H), 5.41 – 5.27 (m, 1H), 5.27 – 5.10 (m, 1H), 2.44 (s, 3H), 2.30 – 2.15 (m, 2H), 2.12 – 1.95 (m, 2H), 1.51 (d, $J$ = 7.0 Hz, 3H).

**$^{13}C$ NMR (126 MHz, DMSO-$d_6$):** δ 173.9, 166.4, 158.8, 156.5 (2C), 149.1, 144.1, 132.1, 127.5, 127.3, 126.9 (2C), 126.4, 125.4, 125.3 (q, $J$ = 3.9 Hz), 123.8, 123.3, 123.2, 122.0, 121.8, 51.2, 48.5, 34.2, 33.9, 32.5, 25.6, 21.9.

**$^{19}F$ NMR (471 MHz, DMSO-$d_6$):** δ -60.77.

**HRMS (ESI-TOF) m/z:** $[M+H]^+$ calc'd for $C_{27}H_{26}F_3N_6O_2$ 523.2064. found: 523.2052.

##### 2-(4-Methoxypyrimidin-5-yl)-1-((1*r*,3*S*)-3-(methylcarbamoyl)cyclobutyl)-*N*-((*S*)-1-(4-(trifluoromethyl)phenyl)ethyl)-1*H*-benzo[*d*]imidazole-7-carboxamide:

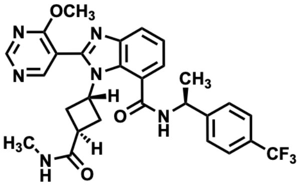


**MWAC-2544**

**Synthesized using General Experimental Procedure for Reduction and Cyclization to form Benzimidazole (B),** white powder (95.0 mg, 67%).

**$^{1}H$ NMR (500 MHz, $CDCl_3$):** δ 8.76 (d, $J$ = 2.0 Hz, 1H), 8.69 (s, 1H), 7.79 (dd, $J$ = 8.1, 1.9 Hz, 1H), 7.62 – 7.42 (m, 4H), 7.35 (d, $J$ = 7.3 Hz, 1H), 7.23 – 7.14 (m, 1H), 6.63 (d, $J$ = 7.8 Hz, 1H), 5.54 (s, 1H), 5.34 – 5.23 (m, 2H), 3.96 (s, 3H), 2.68 (d, $J$ = 3.4 Hz, 3H), 2.52 – 1.89 (m, 5H), 1.62 (d, $J$ = 6.9 Hz, 3H).

**$^{13}C$ NMR (126 MHz, $CDCl_3$):** δ 174.2, 167.3, 166.5, 159.6, 157.6, 148.1, 147.1, 144.3, 131.9, 130.0, 129.7, 126.8, 125.8 (q, *J* = 3.7 Hz, 1C), 125.1, 123.4, 123.1, 123.0, 122.3, 122.2, 114.4, 54.6, 52.0, 49.6, 33.9, 33.7, 30.9, 26.5, 22.0.

**$^{19}F$ NMR (471 MHz, $CDCl_3$):** δ -62.5.

**HRMS (ESI-TOF) m/z:** $[M+H]^+$ calc'd for $C_{28}H_{28}F_3N_6O_3$ 553.2169. found: 553.2156.

##### 1-((1*r*,3*S*)-3-(Methylcarbamoyl)cyclobutyl)-2-(thiazol-5-yl)-*N*-((*S*)-1-(4-(trifluoromethyl)phenyl)ethyl)-1*H*-benzo[*d*]imidazole-7-carboxamide:

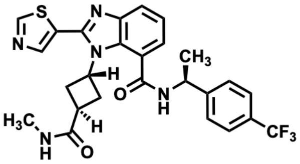


**MWAC-2545**

**Synthesized using General Experimental Procedure for Reduction and Cyclization to form Benzimidazole (B),** white powder (65.0 mg, 56%).

**$^1H$ NMR (500 MHz, DMSO-$d_6$):** δ 9.32 (s, 1H), 9.19 (d, *J* = 7.9 Hz, 1H), 8.26 (s, 1H), 7.81 (dd, *J* = 8.0, 1.2 Hz, 1H), 7.71 (d, *J* = 8.2 Hz, 2H), 7.67 – 7.61 (m, 3H), 7.45 (d, *J* = 7.5 Hz, 1H), 7.32 (t, *J* = 7.7 Hz, 1H), 5.35 (p, *J* = 8.3 Hz, 1H), 5.25 (p, *J* = 7.2 Hz, 1H), 2.65 – 2.58 (m, 1H), 2.57 (d, *J* = 4.5 Hz, 3H), 2.45 – 2.33 (m, 2H), 2.29 – 2.16 (m, 2H), 1.56 (d, *J* = 7.1 Hz, 3H).

**$^{13}C$ NMR (126 MHz, DMSO-$d_6$):** δ 174.5, 167.1, 157.4, 149.9, 146.7, 145.2, 144.4, 132.4, 128.9, 128.0, 127.8, 127.4 (2C), 125.9, 125.8 (q, *J* = 3.3 Hz), 124.0, 123.7, 122.3, 122.1, 51.9, 49.0, 33.9 (d, *J* = 16.5 Hz), 32.8, 31.2, 26.1, 22.4.

**$^{19}F$ NMR (471 MHz, DMSO-$d_6$):** δ -60.77.

**HRMS (ESI-TOF) m/z:** $[M+H]^+$ calc'd for $C_{26}H_{25}F_3N_5O_2S$ 528.1676. found: 528.1664.

##### 1-((1*r*,3*S*)-3-(methylcarbamoyl)cyclobutyl)-2-(oxazol-4-yl)-*N*-((*S*)-1-(4-(trifluoromethyl)phenyl)ethyl)-1*H*-benzo[*d*]imidazole-7-carboxamide:

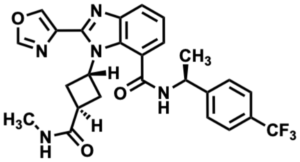


**MWAC-2546**

**Synthesized using General Experimental Procedure for Reduction and Cyclization to form Benzimidazole (B**), white powder (65.0 mg, 58%).

**$^1H$ NMR (500 MHz, DMSO-$d_6$):** δ 9.22 (d, *J* = 7.9 Hz, 1H), 8.79 (d, *J* = 1.1 Hz, 1H), 8.67 (d, *J* = 1.0 Hz, 1H), 7.77 (dd, *J* = 8.0, 1.2 Hz, 1H), 7.71 (d, *J* = 8.2 Hz, 2H), 7.66 (d, *J* = 8.2 Hz, 3H), 7.36 (dd, *J* = 7.4, 1.2 Hz, 1H), 7.29 (t, *J* = 7.7 Hz, 1H), 5.36 (p, *J* = 8.4 Hz, 1H), 5.27 (p, *J* = 7.3 Hz, 1H), 2.73 – 2.63 (m, 1H), 2.58 (d, *J* = 4.5 Hz, 3H), 2.50 – 2.37 (m, 4H), 1.55 (d, *J* = 7.1 Hz, 3H).

**$^{13}C$ NMR (126 MHz, DMSO-$d_6$):** δ 174.3, 166.8, 152.7, 149.4, 146.2, 143.3, 140.4, 137.6, 132.4, 131.7, 127.0 (3C), 125.5, 125.3 (q, $J_{C-F}$ = 3.7 Hz), 123.2 (2C), 121.6, 121.3, 50.8, 48.4, 33.3, 32.1, 30.7, 25.6, 21.9.

**$^{19}F$ NMR (471 MHz, DMSO-$d_6$) :**δ -60.76.

**HRMS (ESI-TOF) m/z:** $[M+H]^+$ calc'd for $C_{26}H_{25}F_3N_5O_3$ 512.1904. found: 512.1893.

**1-((1*r*,3*S*)-3-(Methylcarbamoyl)cyclobutyl)-2-(naphthalen-1-yl)-*N*-((*S*)-1-(4-(trifluoromethyl)phenyl)ethyl)-1*H*-benzo[*d*]imidazole-7-carboxamide:**

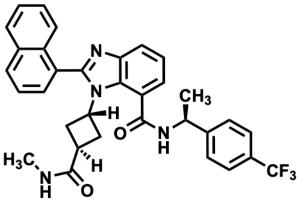


**MWAC-3291**

**Synthesized using General Experimental Procedure for Reduction and Cyclization to form Benzimidazole (B),** white powder (5.0 mg, 4%)

**$^{1}H$ NMR (400 MHz, DMSO-$d_6$):** δ 9.19 (s, 1H), 8.14 (dd, *J* = 7.9, 1.2 Hz, 1H), 8.08 – 8.03 (m, 2H), 7.87 (dd, *J* = 7.9, 1.2 Hz, 1H), 7.77 (d, *J* = 6.9 Hz, 1H), 7.74 – 7.56 (m, 7H), 7.47 (d, *J* = 4.7 Hz, 1H), 7.42 (dd, *J* = 7.5, 1.2 Hz, 1H), 7.34 (t, *J* = 7.7 Hz, 1H), 5.30 – 5.18 (m, 2H), 2.46 (d, *J* = 4.6 Hz, 3H), 2.42 – 2.35 (m, 1H), 2.14 – 1.80 (m, 4H), 1.58 (s, 3H).

**$^{13}C$ NMR (126 MHz, DMSO-$d_6$):** δ 173.8, 166.8, 149.5, 149.5, 144.0, 136.6, 136.0, 130.0, 128.7, 128.7, 128.4, 127.5, 127.2, 126.9, 126.8, 126.4, 125.7, 125.3, 125.3, 125.2, 125.1, 123.0, 123.0, 122.8, 121.5, 121.3, 64.9, 51.1, 48.6, 25.4, 21.8, 15.1.

**$^{19}F$ NMR (376 MHz, DMSO-$d_6$):** δ -60.76 (3F).

**LRMS-ESI (*m/z*):** $[M+H]^{+}$ 571.15; $[M-H^{-}]^{-}$ 569.20.

**1-((1*r*,3*S*)-3-(Methylcarbamoyl)cyclobutyl)-2-(quinolin-4-yl)-*N*-((*S*)-1-(4-(trifluoromethyl)phenyl)ethyl)-1*H*-benzo[*d*]imidazole-7-carboxamide:**

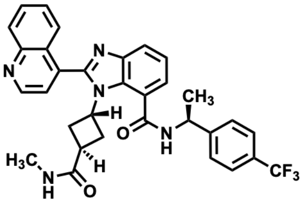


**MWAC-3292**

**Synthesized using General Experimental Procedure for Reduction and Cyclization to form Benzimidazole (B),** white powder (17.0 mg, 26%)

**$^{1}H$ NMR (400 MHz, DMSO-$d_6$):** δ 9.29 – 9.18 (m, 1H), 9.10 (d, *J* = 4.3 Hz, 1H), 8.18 (t, *J* = 7.3 Hz, 2H), 7.92 (d, *J* = 8.0 Hz, 1H), 7.88 (t, *J* = 7.7 Hz, 1H), 7.78 (d, *J* = 4.4 Hz, 1H), 7.76 – 7.61 (m, 5H), 7.57 – 7.45 (m, 2H), 7.38 (t, *J* = 7.7 Hz, 1H), 5.33 – 5.20 (m, 2H), 2.48 (d, *J* = 4.5 Hz, 3H), 2.46 – 2.39 (m, 1H), 2.20 – 1.77 (m, 4H), 1.59 (d, *J* = 6.9 Hz, 3H).

**$^{13}C$ NMR (126 MHz, DMSO-$d_6$):** δ 173.7, 166.6, 150.7, 150.0, 149.4, 147.9, 144.0, 137.4, 131.6, 130.0, 129.5, 128.4, 127.7, 127.5, 127.2, 126.9, 126.7, 125.7, 125.3, 125.2, 123.6, 123.2, 123.0, 122.7, 121.9, 121.8, 51.2, 48.6, 39.9, 32.3, 25.4, 21.8.

**$^{19}F$ NMR (376 MHz, DMSO-$d_6$):** δ -60.77 (3F).

**LRMS-ESI (*m/z*):** $[M+H]^{+}$ 572.15; $[M-H^{-}]^{-}$ 570.10.

**2-(Cinnolin-4-yl)-1-((1*r*,3*S*)-3-(methylcarbamoyl)cyclobutyl)-*N*-((*S*)-1-(4-(trifluoromethyl)phenyl)ethyl)-1*H*-benzo[*d*]imidazole-7-carboxamide:**

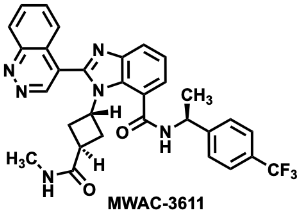


**MWAC-3611**

**Synthesized using General Experimental Procedure for Reduction and Cyclization to form Benzimidazole (B),** light yellow powder (22.0 mg, 42%).

**$^{1}H$ NMR (400 MHz, DMSO-$d_6$):** δ 9.60 (s, 1H), 9.23 (d, *J* = 7.7 Hz, 1H), 8.64 (d, *J* = 8.4 Hz, 1H), 8.34 (d, *J* = 8.3 Hz, 1H), 8.13 – 8.07 (m, 1H), 8.06 – 8.00 (m, 1H), 7.96 (d, *J* = 7.9 Hz, 1H), 7.73 (d, *J* = 8.3 Hz, 2H), 7.66 (d, *J* = 8.2 Hz, 2H), 7.53 (d, *J* = 7.4 Hz, 2H), 7.41 (t, *J* = 7.7 Hz, 1H), 5.39 – 5.29 (m, 1H), 5.29 – 5.22 (m, 1H), 2.48 (d, *J* = 4.6 Hz, 3H), 2.46 – 2.41 (m, 1H), 2.10 – 1.79 (m, 4H), 1.60 (d, *J* = 7.0 Hz, 3H).

**$^{13}C$ NMR (126 MHz, DMSO-$d_6$):** δ 173.6, 166.4, 150.0, 149.4, 149.3, 148.1, 144.3, 144.2, 132.9, 131.9, 131.7, 129.6, 127.6, 127.2, 126.9, 125.7, 125.3, 125.2, 125.0, 124.8, 124.1, 123.3, 123.0, 122.9, 122.2, 122.1, 51.4, 48.7, 32.4, 25.5, 21.7.

**$^{19}F$ NMR (376 MHz, DMSO-$d_6$):** δ -60.77 (3F).

**LRMS-ESI (*m/z*):** $[M+H]^+$ 573.20; $[M-H]^-$ 571.20.

**2-(Isoquinolin-1-yl)-1-((1*r*,3*S*)-3-(methylcarbamoyl)cyclobutyl)-*N*-((*S*)-1-(4-(trifluoromethyl)phenyl)ethyl)-1*H*-benzo[*d*]imidazole-7-carboxamide:**

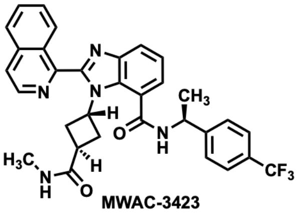


**MWAC-3423**

**Synthesized using General Experimental Procedure for Reduction and Cyclization to form Benzimidazole (B),** white powder (42.0 mg, 49%)

**$^{1}H$ NMR (400 MHz, DMSO-$d_6$):** δ 9.28 (dd, *J* = 8.0, 1.8 Hz, 1H), 8.70 (d, *J* = 5.6 Hz, 1H), 8.51 (dd, *J* = 8.0, 1.8 Hz, 1H), 8.13 (d, *J* = 8.2 Hz, 1H), 8.04 (d, *J* = 5.7 Hz, 1H), 7.95 – 7.84 (m, 2H), 7.81 – 7.64 (m, 5H), 7.52 – 7.43 (m, 2H), 7.36 (t, *J* = 7.7 Hz, 1H), 5.38 – 5.21 (m, 2H), 2.49 (d, *J* = 2.5 Hz, 3H), 2.47 – 2.37 (m, 1H), 2.14 – 1.89 (m, 4H), 1.56 (d, *J* = 7.0 Hz, 3H).

**$^{13}C$ NMR (126 MHz, DMSO-$d_6$):** δ 174.4, 167.1, 151.9, 151.1, 149.9, 143.9, 142.2, 136.7, 131.8, 131.3, 128.9, 128.0, 127.7, 127.6, 127.4, 127.3, 126.1, 125.7, 125.7, 124.0, 123.7, 123.4, 122.4, 122.4, 122.0, 51.6, 48.9, 34.1, 34.0, 32.7, 25.9, 22.4.

**$^{19}F$ NMR (376 MHz, DMSO-$d_6$):** δ -60.76 (3F).

**LRMS-ESI (*m/z*):** $[M+H]^+$ 572.40; $[M-H^-]^-$ 570.25.

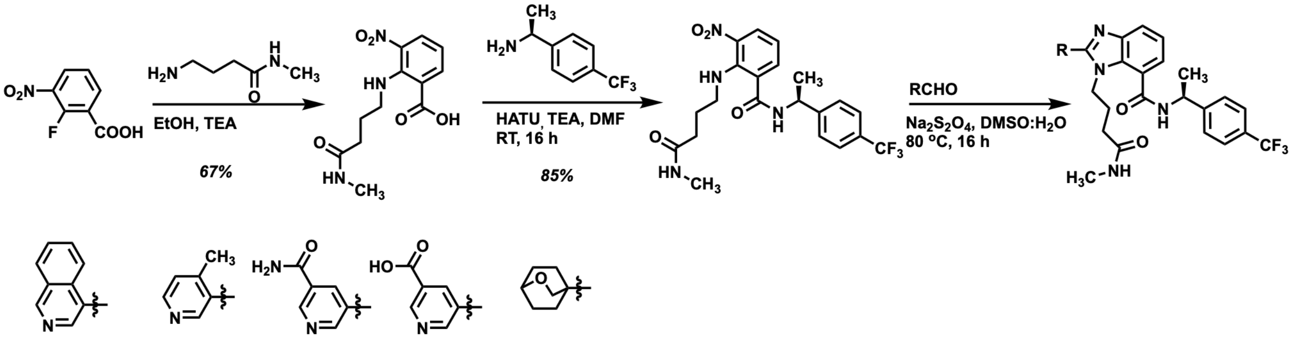


***Scheme 3b. Synthesis of benzimidazole 2-position modifications (west side) with linear chain on the south side***

**2-((4-(Methylamino)-4-oxobutyl)amino)-3-nitrobenzoic acid:**

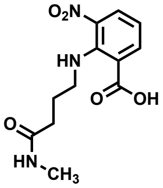


To a solution of 2-fluoro-3-nitrobenzoic acid (500 mg, 2.70 mmol) in EtOH (13.5 mL) was added 4-amino-*N*-methylbutanamide HCl (495 mg, 3.24 mmol) and triethylamine (1.13 mL, 8.10 mmol). The mixture was stirred at room temperature for 3 days. The solvent was evaporated under *vacuo* and the residue treated with aqueous HCl (1M) and extracted with 10% MeOH in DCM (5 X 100 mL). After drying over $Na_2SO_4$, the solvent was evaporated and purified using column chromatography (DCM:MeOH) to afforded 2-((4-(methylamino)-4-oxobutyl)amino)-3-nitrobenzoic acid (511 mg, 67%) as an orange powder.

**$^1H$ NMR (400 MHz, DMSO-$d_6$):** δ 13.55 (s, 1H), 8.57 (bs, 1H), 8.08 (dd, *J* = 7.6, 1.7 Hz, 1H), 7.96 (dd, *J* = 8.2, 1.7 Hz, 1H), 7.70 (app d, *J* = 6.4 Hz, 1H), 6.75 (t, *J* = 7.9 Hz, 1H), 2.82 (t, *J* = 6.9 Hz, 2H), 2.52 (d, *J* = 4.6 Hz, 3H), 2.09 (t, *J* = 7.4 Hz, 2H), 1.77 (p, *J* = 7.2 Hz, 2H).

**LRMS-ESI (*m/z*):** $[M+H]^+$ 282.1; $[M-H]^-$ 208.2.

**(*S*)-2-((4-(Methylamino)-4-oxobutyl)amino)-3-nitro-*N*-(1-(4-(trifluoromethyl)phenyl)ethyl)benzamide:**

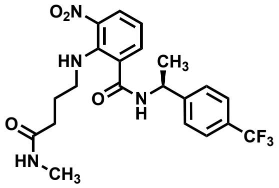


To an ice-cold solution of 2-((4-(methylamino)-4-oxobutyl)amino)-3-nitrobenzoic acid (300 mg, 1.07 mmol) and (1*S*)-1-[4-(trifluoromethyl)phenyl]ethanamine (232 mg, 1.60 mmol) in anhydrous DMF (4.5 mL) was added triethylamine (0.23 mL, 1.60 mmol) and HATU (487 mg, 1.28 mmol). The mixture was warmed to room temperature and stirred for 16h. The reaction was quenched with water and extracted with EtOAc (3 X 100 mL). The combined organic phases were washed with water (50 mL) and brine (50 mL), dried over $Na_2SO_4$. The organic layer was evaporated and purified using column chromatography (Hex:EtOAc) to afforded (*S*)-2-((4-(methylamino)-4-oxobutyl)amino)-3-nitro-*N*-(1-(4 (trifluoromethyl)phenyl)ethyl)benzamide (409 mg, 85%) as a yellow powder.

**$^1H$ NMR (400 MHz, DMSO-$d_6$):** δ 9.15 (d, *J* = 7.7 Hz, 1H), 8.07 (dd, *J* = 8.4, 1.6 Hz, 1H), 8.02 (t, *J* = 5.2 Hz, 1H), 7.75 – 7.65 (m, 3H), 7.58-7.67 (m, 3H), 6.77 (t, *J* = 7.4 Hz, 1H), 5.15 (p, *J* = 7.1 Hz, 1H),.2.99-2.91 (m, 2H), 2.53 (d, *J* = 4.5 Hz, 3H), 2.00 (t, *J* = 7.4 Hz, 2H), 1.68 (p, *J* = 7.2 Hz, 2H), 1.47 (d, *J* = 7.1 Hz, 3H).

**$^{19}F$ NMR (376 MHz, DMSO-$d_6$):** δ -60.81 (3F).

**LRMS-ESI (*m/z*):** $[M+H]^+$ 453.2; $[M-H]^-$ 451.15.

#### (*S*)-2-(Isoquinolin-4-yl)-1-(4-(methylamino)-4-oxobutyl)-*N*-(1-(4-(trifluoromethyl)phenyl)ethyl)-1*H*-benzo[*d*]imidazole-7-carboxamide:

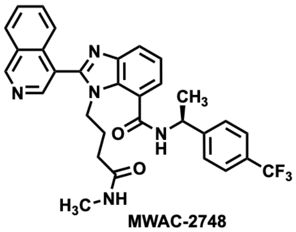


MWAC-2748

**Synthesized using General Experimental Procedure for Reduction and Cyclization to form Benzimidazole (B),** white powder (26.0 mg, 42%).

**$^{1}H$ NMR (400 MHz, DMSO-$d_6$):** δ 9.53 (s, 1H), 9.36 (d, *J* = 7.8 Hz, 1H), 8.72 (s, 1H), 8.30 (dd, *J* = 7.8, 1.5 Hz, 1H), 7.92 (d, *J* = 8.0 Hz, 1H), 7.88 – 7.76 (m, 2H), 7.75 – 7.65 (m, 4H), 7.62 (d, *J* = 8.1 Hz, 1H), 7.52 (d, *J* = 7.5 Hz, 1H), 7.40 (app t, *J* = 7.7 Hz, 2H), 5.27 (p, *J* = 7.2 Hz, 1H), 4.13 – 4.03 (m, 2H), 2.29 (d, *J* = 4.5 Hz, 3H), 1.57 – 1.38 (m, 7H).

**$^{13}C$ NMR (126 MHz, DMSO-$d_6$):** δ 171.1, 166.8, 154.8, 151.6, 149.8, 144.8, 144.7, 134.3, 132.5, 131.2, 128.8, 128.6, 128.1, 128.0, 127.7, 127.4, 126.1, 125.7, 124.2, 123.6, 123.4, 123.1, 122.1, 122.0, 121.9, 49.0, 45.5, 31.7, 26.1, 25.6, 22.5.

**$^{19}F$ NMR (376 MHz, DMSO-$d_6$):** δ -60.81 (3F).

**LRMS-ESI (*m/z*):** $[M+H]^+$ 560.2; $[M-H]^-$ 558.2.

#### (*S*)-1-(4-(Methylamino)-4-oxobutyl)-2-(4-methylpyridin-3-yl)-*N*-(1-(4-(trifluoromethyl)phenyl)ethyl)-1*H*-benzo[*d*]imidazole-7-carboxamide:

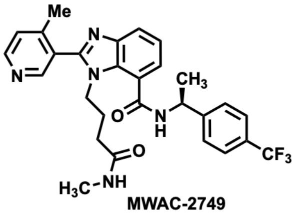


MWAC-2749

**Synthesized using General Experimental Procedure for Reduction and Cyclization to form Benzimidazole (B),** white powder (27.0 mg, 47%).

**$^{1}H$ NMR (400 MHz, DMSO-$d_6$):** δ 9.34 (d, *J* = 7.8 Hz, 1H), 8.64 – 8.57 (m, 2H), 7.85 (dd, *J* = 8.1, 1.1 Hz, 1H), 7.75-7.65 (m, 4H), 7.56 – 7.44 (m, 3H), 7.35 (t, *J* = 7.7 Hz, 1H), 5.26 (p, *J* = 7.1 Hz, 1H), 4.10 – 3.99 (m, 2H), 2.39 (d, *J* = 4.5 Hz, 3H), 2.19 (s, 3H), 1.60 – 1.41 (m, 7H).

**$^{13}C$ NMR (126 MHz, DMSO-$d_6$):** δ 170.8, 166.3, 151.6, 150.4, 150.1, 149.4, 146.8, 144.0, 130.5, 127.6, 127.2, 126.9, 126.6, 125.7, 125.3, 125.2, 123.0, 123.0, 122.6, 121.5, 121.4, 48.6, 44.7, 31.3, 25.6, 25.2, 22.0, 18.7.

**$^{19}F$ NMR (376 MHz, DMSO-$d_6$):** δ -60.80 (3F).

**LRMS-ESI (*m/z*):** $[M+H]^+$ 524.1; $[M-H]^-$ 522.2.

**(*S*)-5-(1-(4-(Methylamino)-4-oxobutyl)-7-((1-(4-(trifluoromethyl)phenyl)ethyl)carbamoyl)-1*H*-benzo[*d*]imidazol-2-yl)nicotinic acid:**

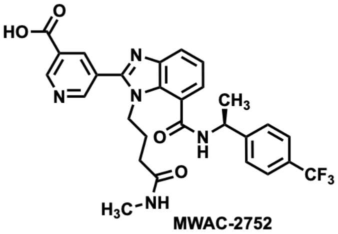


MWAC-2752

**Synthesized using General Experimental Procedure for Reduction and Cyclization to form Benzimidazole (B),** white powder (93.0 mg, 51%).

**$^{1}H$ NMR (400 MHz, DMSO-$d_6$):** δ 13.63 (s, 1H), 9.35 (d, $J$ = 7.9 Hz, 1H), 9.21 (d, $J$ = 2.1 Hz, 1H), 9.13 (d, $J$ = 2.1 Hz, 1H), 8.54 (t, $J$ = 2.1 Hz, 1H), 7.88 (d, $J$ = 8.0 Hz, 1H), 7.73-7.66 (m, 5H), 7.48 (d, $J$ = 7.4 Hz, 2H), 7.37 (t, $J$ = 7.7 Hz, 1H), 5.28 (p, $J$ = 7.1 Hz, 1H), 4.35-4.30 (bs, 2H), 2.34 (d, $J$ = 4.6 Hz, 3H), 1.64 – 1.53 (m, 4H), 1.51 (d, $J$ = 7.0 Hz, 3H).

**$^{13}C$ NMR (126 MHz, DMSO-$d_6$):** δ 170.7, 166.3, 165.7, 153.0, 151.5, 150.8, 149.3, 144.0, 137.7, 131.2, 127.6, 127.3, 126.9, 126.5, 126.4, 125.7, 125.2, 123.3, 123.0, 122.8, 121.7, 121.7, 48.5, 44.9, 30.9, 25.3, 25.1, 22.0.

**$^{19}F$ NMR (376 MHz, DMSO-$d_6$):** δ -60.79 (3F).

**LRMS-ESI (*m/z*):** $[M+H]^{+}$ 554.0; $[M-H]^{-}$ 552.1.

**(*S*)-2-(5-Carbamoylpyridin-3-yl)-1-(4-(methylamino)-4-oxobutyl)-*N*-(1-(4-(trifluoromethyl)phenyl)ethyl)-1*H*-benzo[*d*]imidazole-7-carboxamide:**

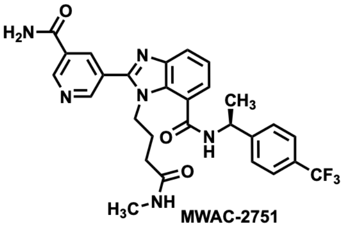


MWAC-2751

**Synthesized using General Experimental Procedure for Amide Coupling (C) of MWAC-2752 with $NH_4Cl$,** white powder (6.0 mg, 10%).

**$^{1}H$ NMR (400 MHz, DMSO-$d_6$):** δ 9.37 (d, $J$ = 7.9 Hz, 1H), 9.18 (d, $J$ = 2.1 Hz, 1H), 9.04 (d, $J$ = 2.1 Hz, 1H), 8.54 (t, $J$ = 2.1 Hz, 1H), 8.35 (s, 1H), 7.88 (dd, $J$ = 8.1, 1.1 Hz, 1H), 7.82 – 7.65 (m, 5H), 7.56 – 7.45 (m, 2H), 7.37 (t, $J$ = 7.7 Hz, 1H), 5.28 (p, $J$ = 7.3 Hz, 1H), 4.33 (d, $J$ = 7.3 Hz, 2H), 2.37 (d, $J$ = 4.5 Hz, 3H), 1.71 – 1.54 (m, 4H), 1.51 (d, $J$ = 7.0 Hz, 3H).

**$^{13}C$ NMR (126 MHz, DMSO-$d_6$):** δ 170.8, 166.3, 165.7, 151.9, 151.8, 149.7, 149.3, 143.9, 135.7, 131.1, 129.3, 127.6, 127.3, 127.0, 126.0, 125.7, 125.3, 123.3, 123.0, 122.8, 121.7, 121.6, 48.5, 44.9, 31.0, 25.4, 25.2, 22.0.

**$^{19}F$ NMR (376 MHz, DMSO-$d_6$):** δ -60.79 (3F).

**LRMS-ESI (*m/z*):** $[M+H]^{+}$ 553.0; $[M-H]^{-}$ 551.1.

##### (*S*)-2-(2-Oxabicyclo[2.2.2]octan-4-yl)-1-(4-(methylamino)-4-oxobutyl)-*N*-(1-(4-(trifluoromethyl)phenyl)ethyl)-1*H*-benzo[*d*]imidazole-7-carboxamide:

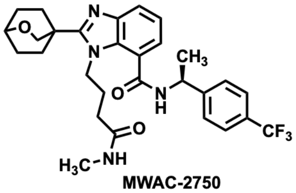


**MWAC-2750**

**Synthesized using General Experimental Procedure for Reduction and Cyclization to form Benzimidazole (B),** white powder (29.0 mg, 48%).

**$^1H$ NMR (400 MHz, DMSO-$d_6$):** δ 9.26 (d, *J* = 7.8 Hz, 1H), 7.80 – 7.63 (m, 6H), 7.33 – 7.27 (m, 1H), 7.22 (t, *J* = 7.7 Hz, 1H), 5.25 (p, *J* = 7.1 Hz, 1H), 4.55 – 4.35 (m, 2H), 4.19 (s, 2H), 3.83 (s, 1H), 2.57 (d, *J* = 4.5 Hz, 3H), 2.37-2.27 (m, 2H), 2.08 – 1.90 (m, 6H), 1.78 – 1.59 (m, 4H), 1.47 (d, *J* = 7.0 Hz, 3H).

**$^{13}C$ NMR (126 MHz, DMSO-$d_6$):** δ 171.3, 166.6, 157.3, 149.5, 142.8, 131.4, 127.6, 127.2, 126.8, 125.7, 125.3, 123.0, 122.6, 122.2, 121.0, 120.7, 70.2, 64.1, 48.5, 44.9, 34.4, 31.4, 27.4, 27.3, 26.0, 25.8, 25.8, 25.4, 22.1.

**$^{19}F$ NMR (376 MHz, DMSO-$d_6$):** δ -60.79 (3F).

**LRMS-ESI (m/z):** $[M+H]^+$ 543.4; $[M-H]^-$ 541.2.

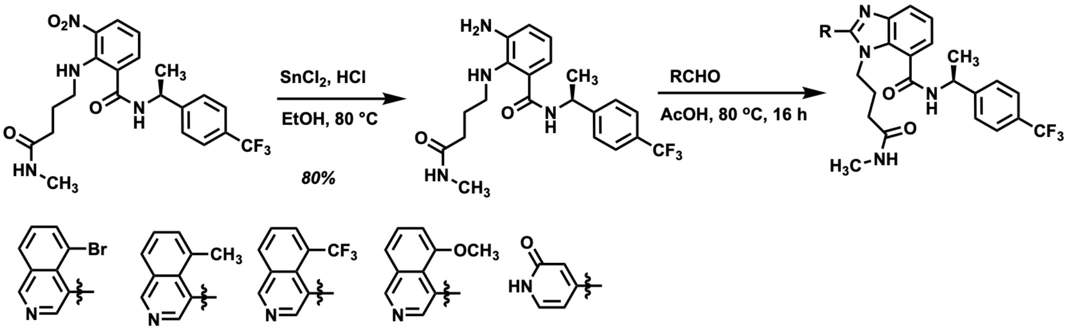


**Scheme 3c. Synthesis of benzimidazole 2-position modifications (west side) with linear chain on the south side (part 2)**

#### General Experimental Procedure for Reduction of Nitro to Amine.

##### (*S*)-3-Amino-2-((4-(methylamino)-4-oxobutyl)amino)-*N*-(1-(4-(trifluoromethyl)phenyl)ethyl)benzamide:

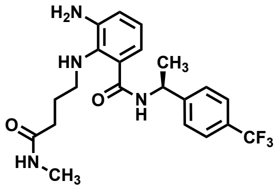


(*S*)-2-((4-(methylamino)-4-oxobutyl)amino)-3-nitro-*N*-(1-(4-(trifluoromethyl)phenyl)ethyl)benzamide (645 mg, 1.43 mmol) and stannous chloride dihydrate (1.61 g, 7.13 mmol) were suspended in ethanol (28.5 mL). A 12 M aqueous HCl solution (0.83 mL, 9.95 mmol) was added dropwise, and the mixture was heated to 80 °C with stirring for 1h. The reaction mixture was poured into a mixture of crushed ice and a saturated aqueous solution of $NaHCO_3$. The mixture was extracted with DCM:MeOH 9:1 (3 X 100 mL). The combined organic layers were washed with brine (50 mL), dried over $Na_2SO_4$, filtered and concentrated under reduced pressure to afford crude product, which was purified by column chromatography (DCM:MeOH) to yield (*S*)-3-amino-2-((4-(methylamino)-4-oxobutyl)amino)-*N*-(1-(4-(trifluoromethyl)phenyl)ethyl)benzamide (484 mg, 80%) as a dark orange powder.

**$^1H$ NMR (400 MHz, DMSO-$d_6$):** δ 9.04 (d, $J$ = 7.7 Hz, 1H), 7.72 – 7.63 (m, 3H), 7.58 (d, $J$ = 8.0 Hz, 2H), 6.90 – 6.81 (m, 1H), 6.80 – 6.70 (m, 2H), 5.18 – 5.05 (m, 2H), 4.76 (s, 2H), 2.72 (app q, $J$ = 7.6 Hz, 2H), 2.53 (d, $J$ = 4.2 Hz, 3H), 2.00 (t, $J$ = 7.8 Hz, 2H), 1.67 – 1.48 (m, 2H), 1.45 (d, $J$ = 6.7 Hz, 3H).

**$^{19}F$ NMR (376 MHz, DMSO-$d_6$):** δ -60.76 (3F).

**LRMS-ESI (m/z):** $[M+H]^+$ 423.85; $[M-H^-]^-$ 421.05.

##### 5-Bromoisoquinoline-4-carbaldehyde:

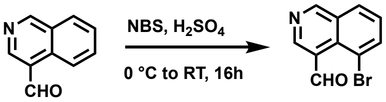


*N*-bromosuccinimide (NBS) (702 mg, 3.94 mmol) was added to an ice-cold solution of isoquinoline-4-carbaldehyde (500 mg, 3.18 mmol) in sulfuric acid (5.09 mL, 95.4 mmol). The mixture was warmed to room temperature and stirred for 16h.The reaction mixture was poured into a mix of crushed ice and a saturated aqueous solution of $NaHCO_3$. The precipitate was collected by filtration and washed with water. The solid was then purified by column chromatography (Hex : EtOAc) to afford 5-bromoisoquinoline-4-carbaldehyde (364 mg, 48%) as an off-white powder. *Note 174 mg (22%) of 8-bromoisoquinoline-4-carbaldehyde were also isolated.*

**$^1H$ NMR (400 MHz, $CDCl_3$):** δ 11.48 (s, 1H), 9.36 (s, 1H), 8.77 (s, 1H), 8.11 (d, $J$ = 7.4 Hz, 1H), 8.06 (d, $J$ = 8.1 Hz, 1H), 7.56 (t, $J$ = 6.9 Hz, 1H).

**LRMS-ESI (m/z):** $[M+H]^+$ 235.80, 237.95.

#### General Experimental Procedure for Cyclization to form Benzimidazole using Acidic Condition (G).

##### (*S*)-2-(5-Bromoisoquinolin-4-yl)-1-(4-(methylamino)-4-oxobutyl)-*N*-(1-(4-(trifluoromethyl)phenyl)ethyl)-1*H*-benzo[*d*]imidazole-7-carboxamide:

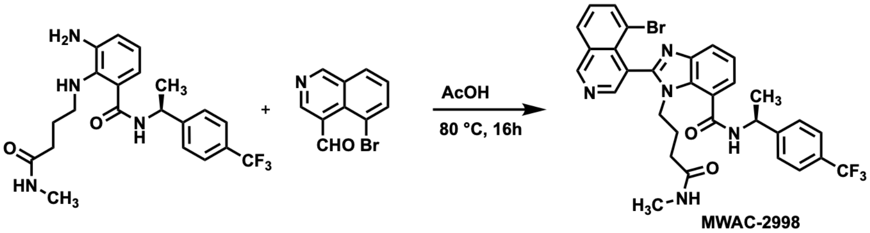


**MWAC-2998**

Acetic acid (0.070 mL, 1.20 mmol) was added to a solution of (*S*)-3-amino-2-((4-(methylamino)-4-oxobutyl)amino)-*N*-(1-(4-(trifluoromethyl)phenyl)ethyl)benzamide (50.0 mg, 0.120 mmol) and 5-bromoisoquinoline-4-carbaldehyde (36.0 mg, 0.150 mmol) in DMSO (1.2 mL). The mixture was heated at 80°C and stirred for 16h. After cooling, the mixture was quenched with a saturated aqueous solution of $NaHCO_3$ (5 mL) and extracted washed with EtOAc (3 X 50 mL). The combined organic layers were washed with a saturated aqueous solution of $NaHCO_3$ (50 mL), water (50 mL) and brine (50 mL), dried over $Na_2SO_4$ and evaporated under *vacuo* to yield crude product. The crude product was purified by reverse-phase chromatography ($H_2O$:$CH_3CN$) to afford (*S*)-2-(5-bromoisoquinolin-4-yl)-1-(4-(methylamino)-4-oxobutyl)-*N*-(1-(4-(trifluoromethyl)phenyl)ethyl)-1*H*-benzo[*d*]imidazole-7-carboxamide (61.0 mg, 81%) as a white powder.

**$^1H$ NMR (400 MHz, MeOD-$d_4$):** (*atropisomers observed*): δ 9.54 (d, *J* = 6.1 Hz, 1H), 8.66 (d, *J* = 16.6 Hz, 1H), 8.35 (dd, *J* = 8.2, 5.1 Hz, 1H), 8.20 (dd, *J* = 7.6, 5.4 Hz, 1H), 7.94 – 7.83 (m, 1H), 7.74 – 7.66 (m, 3H), 7.64 (s, 2H), 7.61 – 7.51 (m, 1H), 7.51 – 7.39 (m, 1H), 5.38 – 5.26 (m, 1H), 4.40 – 4.22 (m, 1H), 3.76 – 3.57 (m, 1H), 2.46 (*atr 1*, d, *J* = 26.0 Hz, 1.5H), 2.40 (*atr 2,* d, *J* = 26.0 Hz, 1.5H), 1.97 – 1.70 (m, 2H), 1.66 – 1.49 (m, 5H).

**$^{13}C$ NMR (126 MHz, MeOD-$d_4$):** (*atropisomers observed*): δ 174.5, 174.4, 169.6, 169.4, 157.5, 157.4, 148.1, 148.0, 144.8, 144.8, 139.9, 139.9, 133.9, 131.5, 130.6, 130.3, 130.3, 128.1, 128.0, 126.6, 126.6, 125.1, 124.7, 123.7, 123.7, 123.5, 123.4, 122.7, 122.5, 122.1, 118.6, 50.9, 50.8, 46.8, 33.1, 33.0, 26.9, 26.7, 26.1, 26.0, 22.3, 22.2.

**$^{19}F$ NMR (376 MHz, DMSO-$d_6$):** δ -63.91 (3F).

**LRMS-ESI (m/z):** $[M+H]^+$ 638.10, 640.15; $[M-H]^-$ 636.05, 638.10.

#### (*S*)-1-(4-(Methylamino)-4-oxobutyl)-2-(5-methylisoquinolin-4-yl)-*N*-(1-(4-(trifluoromethyl)phenyl)ethyl)-1*H*-benzo[*d*]imidazole-7-carboxamide:

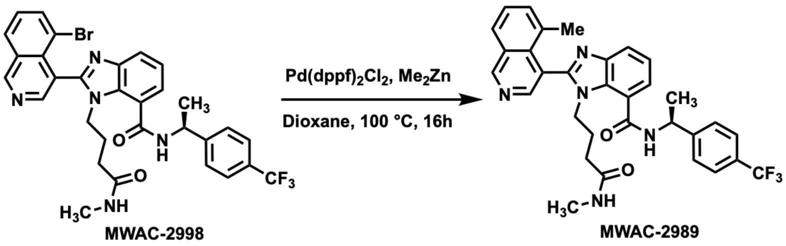


To a degassed solution of **MWAC-2998** (30.0 mg, 0.047 mmol) in 1,4-dioxane (0.5 mL) under $N_2$ atm was added 1,1'-*bis*(diphenylphosphino)ferrocene-palladium(II) dichloride (3.40 mg, 0.005 mmol). The mixture was degassed again and heated to 40°C. Dimethylzinc (2M in toluene) (0.120 mL, 0.230 mmol) was added and the mixture heated to 100°C with stirring for 16h. After cooling, the mixture was quenched with MeOH (0.2 mL) and then with a saturated aqueous $NH_4Cl$ solution (5 mL). The mixture was extracted with EtOAc (3 X 20 mL). The combined organic layers were washed with water (20 mL) and brine (20 mL), dried over $Na_2SO_4$ and concentrated *in vacuo*. The crude material was purified by column chromatography (DCM:MeOH) followed by reverse-phase chromatography ($H_2O$:ACN) to afford (*S*)-1-(4-(methylamino)-4-oxobutyl)-2-(5-methylisoquinolin-4-yl)-*N*-(1-(4-(trifluoromethyl)phenyl)ethyl)-1*H*-benzo[*d*]imidazole-7-carboxamide (19.0 mg, 70%) as a white powder.

**$^1H$ NMR (400 MHz, DMSO-$d_6$):** (*atropisomers observed*): δ 9.50 (d, *J* = 7.8 Hz, 1H), 9.35 (dd, *J* = 11.5, 7.7 Hz, 1H), 8.57 (d, *J* = 11.4 Hz, 1H), 8.21 – 8.13 (m, 1H), 7.88 (dd, *J* = 8.1, 1.1 Hz, 1H), 7.77 – 7.61 (m, 6H), 7.54 – 7.43 (m, 2H), 7.43 – 7.32 (m, 1H), 5.24 (q, *J* = 7.3 Hz, 1H), 4.45 – 4.04 (m, 1H), 3.63 – 3.48 (m, 1H), 2.36 (*atr 1,* d, *J* = 4.5 Hz, 1.5H), 2.30 (*atr 2,* d, *J* = 4.5 Hz, 1.5H), 1.83 (*atr 1,* s, 1.5H), 1.81 (*atr 2,* s, 1.5H), 1.73 – 1.64 (m, 2H), 1.55 – 1.44 (m, 5H).

**$^{13}C$ NMR (126 MHz, DMSO-$d_6$):** (*atropisomers observed*): δ 170.8, 170.7, 166.3, 166.3, 155.4, 152.9, 152.9, 149.3, 145.7, 145.6, 143.7, 143.7, 134.3, 132.9, 132.9, 132.8, 130.3, 130.2, 128.6, 127.8, 127.4, 126.9, 126.8, 125.3, 125.3, 125.2, 125.2, 122.6, 122.5, 121.5, 121.4, 120.8, 120.7, 48.6, 48.5, 44.8, 31.6, 31.5, 25.5, 25.2, 25.1, 22.0, 21.9, 19.6, 19.4.

**$^{19}F$ NMR (376 MHz, DMSO-$d_6$):** (*atropisomers observed*): δ -60.79(*atr 1,* 1.5F), -60.83 (*atr 2,* 1.5F)

**LRMS-ESI (m/z):** $[M+H]^+$ 574.30; $[M-H]^-$ 571.95.

##### 4-Bromo-5-(trifluoromethyl)Isoquinoline:[3]

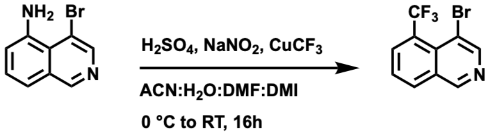


4-bromoisoquinolin-5-amine (1.00 g, 4.48 mmol) was suspended in water (2 mL) and sulfuric acid (0.480 mL, 8.97 mmol) was added. The mixture was cooled to 0°C and stirred for 10 min, and then a 2M solution of sodium nitrite in water (2.24 mL, 4.48 mmol) was added, followed by acetonitrile (50 mL). The mixture was warmed to room temperature and stirred for 30min. The crude solution of (trifluoromethyl)copper (0.2 M, 67.0 mL, 13.4 mmol) in DMF : DMI (1,3-Dimethyl-2-imidazolidinone) step was added, and the reaction was stirred at room temperature for 16h. The reaction was cooled to 0°C, quenched with 30% ammonium hydroxide solution (10 mL) and extracted with DCM (3 X 100 mL). The combined organic layers were washed with 30% ammonium hydroxide solution to remove excess copper and then brine. After drying over $Na_2SO_4$ the solvent was evaporated under reduced pressure, and the crude material was purified using column chromatography (Hex:EtOAc) to afford 4-bromo-5-(trifluoromethyl)isoquinoline (198 mg, 16%) as a brown solid.

**$^1H$ NMR (400 MHz, $CDCl_3$):** δ 9.25 (s, 1H), 9.00 (s, 1H), 8.33 (d, $J$ = 8.1 Hz, 1H), 8.21 (d, $J$ = 8.1 Hz, 1H), 7.73 (t, $J$ = 7.8 Hz, 1H).

**$^{19}F$ NMR (376 MHz, $CDCl_3$):** δ -50.72 (3F).

**LRMS-ESI (m/z):** $[M+H]^+$ 275.90, 277.90.

#### General Experimental Procedure for Formylation.

##### 5-(Trifluoromethyl)isoquinoline-4-carbaldehyde:

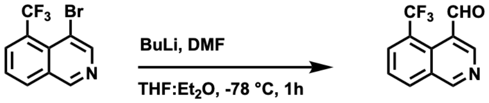


A solution of 4-bromo-5-(trifluoromethyl)isoquinoline (99.0 mg, 0.360 mmol) in an anhydrous 1:1 mixture of THF:$Et_2O$ (7 mL) was cooled to -78°C, then a 2.5M solution of *n*-BuLi (0.220 mL, 0.540 mmol) in hexane was added. The mixture was stirred at -78°C for 30 min, then DMF (0.070 mL, 0.900 mmol) was added dropwise. The mixture was stirred at -78°C for 30 min then quenched with ethanol (5 mL). The solution was treated with a saturated aqueous $NH_4Cl$ solution and extracted with EtOAc (3 X 20 mL). The combined organic layers were washed with a saturated aqueous $NH_4Cl$ solution (50 mL), water (50 mL) and brine (50 mL). After drying over $Na_2SO_4$ the solvent was evaporated under *vacuo,* and the crude material was purified using column chromatography (Hex:EtOAc) to afford 5-(trifluoromethyl)isoquinoline-4-carbaldehyde (22.0 mg, 27%) as a white solid.

**$^1H$ NMR (400 MHz, $CDCl_3$):** δ 10.72 (s, 1H), 9.49 (s, 1H), 9.02 (s, 1H), 8.34 (d, *J* = 7.7 Hz, 2H), 7.83 (t, *J* = 7.8 Hz, 1H).

**$^{19}F$ NMR (376 MHz, $CDCl_3$):** δ -57.63 (3F).

**LRMS-ESI (m/z):** $[M+H]^+$ 226.05.

##### (*S*)-1-(4-(Methylamino)-4-oxobutyl)-2-(5-(trifluoromethyl)isoquinolin-4-yl)-*N*-(1-(4-(trifluoromethyl)phenyl)ethyl)-1*H*-benzo[*d*]imidazole-7-carboxamide:

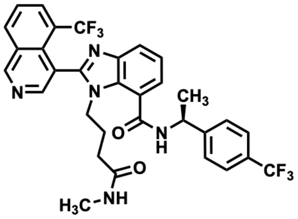


MWAC-2990

**Synthesized using General Experimental Procedure for Cyclization to form Benzimidazole using Acidic Condition (G),** white powder (6.0 mg, 10%).

**$^1H$ NMR (400 MHz, DMSO-$d_6$):** (*atropisomers observed*): δ 9.70 (dd, *J* = 10.1, 2.6 Hz, 1H), 9.29 (t, *J* = 9.5 Hz, 1H), 8.61 – 8.73 (m, 2H), 8.41 (d, *J* = 7.4 Hz, 1H), 7.98 (s, 1H), 7.84 (d, *J* = 8.1 Hz, 1H), 7.73 (t, *J* = 4.9 Hz, 1H), 7.71 – 7.61 (m, 3H), 7.54 – 7.42 (m, 2H), 7.36 (q, *J* = 8.6 Hz, 1H), 5.23 (d, *J* = 7.4 Hz, 1H), 4.24 (q, *J* = 14.0 Hz, 1H), 3.59 – 3.48 (m, 1H), 2.37 (*atr 1*, s, 1.5H), 2.28 (*atr 2*, s, 1.5H), , 1.80 – 1.63 (m, 2H), 1.53 – 1.43 (m, 5H).

**$^{13}C$ NMR (126 MHz, DMSO-$d_6$):** (*atropisomers observed*): δ 171.4, 171.2, 166.9, 166.8, 156.6, 152.3, 150.1, 149.8, 149.1, 144.3, 135.4, 133.5, 130.9, 130.7, 130.3, 129.3, 128.0, 127.6, 127.4, 127.3, 125.7, 123.6, 123.2, 123.0, 122.9, 121.9, 121.5, 120.1, 120.0, 70.2, 49.0, 45.6, 32.0, 26.1, 25.8, 25.7, 25.5, 22.6, 22.3.

**$^{19}F$ NMR (376 MHz, DMSO-$d_6$):** (*atropisomers observed*): δ -56.06 (*atr 1*, 1.5F), -56.36 (*atr 2*, 1.5F), -60.79 (*atr 1*, 1.5F), -60.83 (*atr 2*, 1.5F).

**LRMS-ESI (*m/z*):** $[M+H]^+$ 628.45; $[M-H]^-$ 626.20.

##### (*S*)-2-(5-Methoxyisoquinolin-4-yl)-1-(4-(methylamino)-4-oxobutyl)-*N*-(1-(4-(trifluoromethyl)phenyl)ethyl)-1*H*-benzo[*d*]imidazole-7-carboxamide:

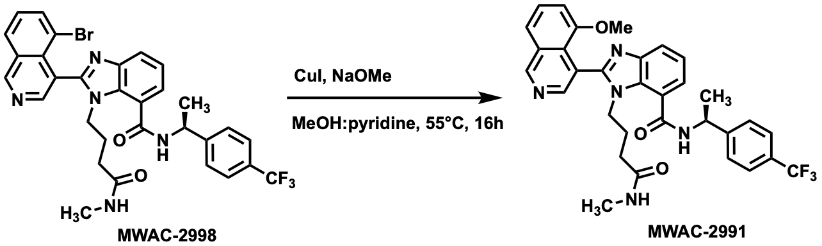

A freshly prepared 10% methanolic solution of sodium methoxide (0.240 mL, 0.430 mmol ) was added dropwise to a solution of **MWAC-2998** (45.0 mg, 0.700 mmol) and copper iodide (6.70 mg, 0.035 mmol) in a 1:1 mixture of MeOH and pyridine (1 mL). The mixture was heated to 55°C and stirred for 16h. After cooling the reaction was quenched with 10% aqueous ammonia and extracted with a 10% solution of methanol in DCM (3 X 30 mL). The combined organic layers were dried over $Na_2SO_4$ and evaporated. The crude was purified by column chromatography (DCM:MeOH) followed by reverse-phase chromatography ($H_2O$ : ACN) to afford (*S*)-2-(5-methoxyisoquinolin-4-yl)-1-(4-(methylamino)-4-oxobutyl)-*N*-(1-(4-(trifluoromethyl)phenyl)ethyl)-1*H*-benzo[*d*]imidazole-7-carboxamide (10.0 mg, 24%) as a white powder.

**$^{1}H$ NMR (400 MHz, DMSO-$d_6$):** (*atropisomers observed*): δ 9.46 (d, *J* = 7.1 Hz, 1H), 9.32 (t, *J* = 8.0 Hz, 1H), 8.52 (d, *J* = 14.6 Hz, 1H), 7.89 – 7.77 (m, 2H), 7.76 – 7.60 (m, 5H), 7.51 – 7.22 (m, 4H), 5.25 (q, *J* = 7.1 Hz, 1H), 4.41 – 4.04 (m, 1H), 3.67 – 3.54 (m, 1H), 3.50 (d, *J* = 4.1 Hz, 3H), 2.31 (*atr 1,* d, *J* = 4.6 Hz, 1.5H), 2.27 (*atr 1,* d, *J* = 4.5 Hz, 1.5H), 1.68 – 1.58 (m, 2H), 1.56 – 1.36 (m, 5H).

**$^{13}C$ NMR (126 MHz, DMSO-$d_6$):** (*atropisomers observed*): δ 171.3, 167.0, 154.5, 154.4, 150.1, 145.8, 144.2, 130.9, 129.3, 129.1, 128.0, 127.7, 127.4, 127.3, 126.0, 125.8, 125.6, 123.0, 122.6, 121.6, 121.1, 120.8, 119.9, 111.4, 56.7, 55.3, 49.0, 45.1, 32.0, 25.7, 25.6, 22.4.

**$^{19}F$ NMR (376 MHz, DMSO-$d_6$):** (*atropisomers observed*): δ -60.77(*atr 1,* 1.5F), -60.83 (*atr 2,* 1.5F)

**LRMS-ESI (m/z):** $[M+H]^+$ 590.17; $[M-H]^-$ 588.19.

##### (*S*)-1-(4-(Methylamino)-4-oxobutyl)-2-(2-oxo-1,2-dihydropyridin-4-yl)-*N*-(1-(4-(trifluoromethyl)phenyl)ethyl)-1*H*-benzo[*d*]imidazole-7-carboxamide:

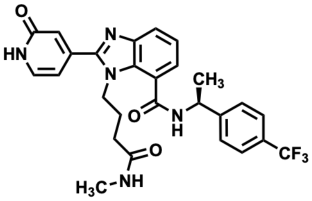


**MWAC-2997**

**Synthesized using General Experimental Procedure for Cyclization to form Benzimidazole using Acidic Condition (G),** white powder (31.0 mg, 83%).

**$^{1}H$ NMR (400 MHz, DMSO-$d_6$):** δ 11.89 (s, 1H), 9.33 (d, *J* = 7.8 Hz, 1H), 7.85 (dd, *J* = 8.0, 1.1 Hz, 1H), 7.72 (d, *J* = 8.3 Hz, 2H), 7.68 (d, *J* = 8.3 Hz, 2H), 7.60 – 7.51 (m, 2H), 7.46 (dd, *J* = 7.4, 1.2 Hz, 1H), 7.35 (t, *J* = 7.7 Hz, 1H), 6.60 (d, *J* = 1.9 Hz, 1H), 6.43 (dd, *J* = 6.7, 1.7 Hz, 1H), 5.28 (p, *J* = 7.1 Hz, 1H), 4.36 – 4.28 (m, 2H), 2.44 (d, *J* = 4.5 Hz, 3H), 1.67 – 1.55 (m, 4H), 1.50 (d, *J* = 7.1 Hz, 3H).

**$^{13}C$ NMR (126 MHz, DMSO-$d_6$):** δ 170.8, 166.3, 161.8, 152.4, 149.3, 143.7, 142.4, 136.1, 131.1, 127.6, 127.3, 126.9, 125.7, 125.2, 123.4, 123.0, 122.8, 121.8, 121.7, 120.7, 105.5, 48.5, 44.9, 31.3, 25.6, 25.2, 22.0.

**$^{19}F$ NMR (376 MHz, DMSO-$d_6$):** δ -60.79 (3F).

**LRMS-ESI (*m/z*):** $[M+H]^+$ 526.20; $[M-H]^-$ 524.21.

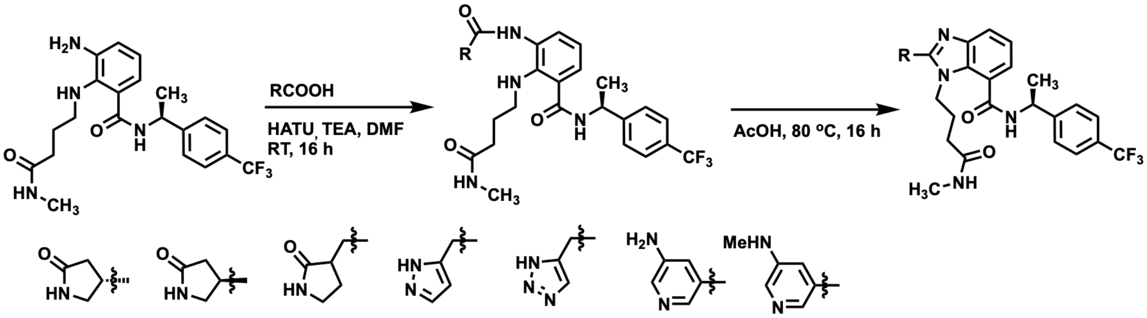


***Scheme 3d. Synthesis of benzimidazole 2-position modifications (west side) with linear chain on the South Side (part 3)***

##### *N*-(2-((4-(Methylamino)-4-oxobutyl)amino)-3-(((*S*)-1-(4-(trifluoromethyl)phenyl)ethyl)carbamoyl)phenyl)-5-oxopyrrolidine-3-carboxamide

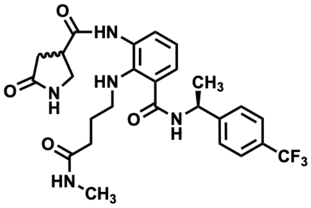


**Synthesized using General Experimental Procedure for Amide Coupling (C),** sticky solid (26.0 mg, 69%).

**$^{1}H$ NMR (400 MHz, Methanol-$d_4$):** (*mixture of diastereomers*) δ 7.70 – 7.52 (m, 4H), 7.41 (*dia 1*, dd, $J$ = 7.7, 1.5 Hz, 0.5H), 7.21 (*dia 2,* ddd, $J$ = 8.3, 7.5, 3.6 Hz, 0.5H), 7.02 – 6.91 (m, 1H), 6.87 (*dia 1,* dd, $J$ = 7.4, 1.4 Hz, 0.5H), 6.80 (*dia 2,* dd, $J$ = 7.5, 1.4 Hz, 0.5H), 5.24 (*dia 1,* q, $J$ = 7.0 Hz, 0.5H), 5.13 (*dia 2,* q, $J$ = 7.0 Hz, 0.5H), 3.72 – 3.54 (m, 1H), 3.42 – 3.32 (m, 1H), 3.31 (t, $J$ = 1.6 Hz, 2H), 3.28 – 3.18 (*dia 1,* m, 0.5H), 2.87 (t, $J$ = 7.1 Hz, 1H), 2.66 (d, $J$ = 6.3 Hz, 3H), 2.61 – 2.46 (*dia 2,* m, 0.5H), 2.37 – 2.15 (m, 1H), 2.14 – 2.03 (m, 1H), 1.89 – 1.78 (m, 1H), 1.70 – 1.60 (m, 1H), 1.59 – 1.51 (m, 3H), 1.51 – 1.43 (m, 1H).

**$^{19}F$ NMR (376 MHz, DMSO-$d_6$):** δ -63.86 (3F).

**LRMS-ESI (*m/z*):** $[M+H]^{+}$ 534.30; $[M-H]^{-}$ 532.20.

##### 1-(4-(Methylamino)-4-oxobutyl)-2-((*S*)-5-oxopyrrolidin-3-yl)-*N*-((*S*)-1-(4-(trifluoromethyl)phenyl)ethyl)-1*H*-benzo[*d*]imidazole-7-carboxamide:

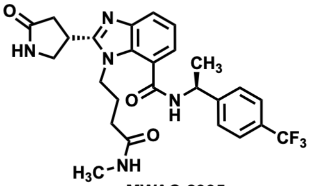


MWAC-2995

**Synthesized using General Experimental Procedure for Cyclization to form Benzimidazole using Acidic Condition (G),** white powder (26.0 mg, 69%, *ee* = 43% determined by chiral SFC).

**$^{1}H$ NMR (400 MHz, DMSO-$d_6$):** δ 9.26 (d, $J$ = 7.8 Hz, 1H), 7.80 – 7.64 (m, 7H), 7.42 – 7.30 (m, 1H), 7.24 (t, $J$ = 7.7 Hz, 1H), 5.25 (t, $J$ = 7.3 Hz, 1H), 4.31 – 4.11 (m, 2H), 4.10 – 3.98 (m, 1H), 3.75 – 3.66 (m, 1H), 3.60 – 3.49 (m, 1H), 2.63 (dd, $J$ = 8.1, 3.9 Hz, 2H), 2.54 (d, $J$ = 4.5 Hz, 3H), 1.99 – 1.81 (m, 2H), 1.72 – 1.53 (m, 2H), 1.49 (d, $J$ = 7.0 Hz, 3H).

**$^{13}C$ NMR (126 MHz, DMSO-$d_6$):** δ 175.1, 171.3, 166.6, 156.8, 149.3, 143.1, 130.9, 130.8, 127.6, 126.9, 126.4, 125.7, 125.3, 123.0, 122.2, 122.1, 120.8, 48.5, 45.9, 43.4, 35.6, 31.6, 31.3, 25.8, 25.4, 22.0.

**$^{19}F$ NMR (376 MHz, DMSO-$d_6$):** δ -60.78 (3F).

**LRMS-ESI (*m/z*):** $[M+H]^+$ 516.20; $[M-H]^-$ 514.10.

##### 1-(4-(Methylamino)-4-oxobutyl)-2-((*R*)-5-oxopyrrolidin-3-yl)-*N*-((*S*)-1-(4-(trifluoromethyl)phenyl)ethyl)-1*H*-benzo[*d*]imidazole-7-carboxamide:

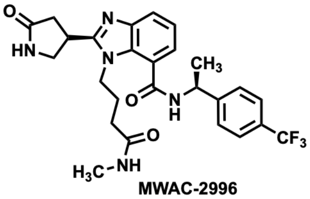


**MWAC-2996**

**Synthesized using General Experimental Procedure for Cyclization to form Benzimidazole using Acidic Condition (G),** white powder (18.0 mg, 75%, *ee* = 47% determined by chiral SFC).

**$^1H$ NMR (400 MHz, DMSO-$d_6$):** δ 9.26 (d, $J$ = 7.9 Hz, 1H), 7.94 – 7.55 (m, 7H), 7.37 – 7.29 (m, 1H), 7.24 (t, $J$ = 7.7 Hz, 1H), 5.27 (q, $J$ = 7.3 Hz, 1H), 4.22 (t, $J$ = 7.8 Hz, 2H), 4.11 – 3.98 (m, 1H), 3.76 – 3.66 (m, 1H), 3.60 – 3.47 (m, 1H), 2.70 – 2.59 (m, 2H), 2.55 (d, $J$ = 4.6 Hz, 3H), 1.98 – 1.79 (m, 2H), 1.75 – 1.55 (m, 2H), 1.49 (d, $J$ = 7.1 Hz, 3H).

**$^{13}C$ NMR (101 MHz, DMSO-$d_6$):** δ 175.1, 171.3, 166.6, 156.8, 149.4, 143.1, 130.9, 127.6, 127.3, 126.9, 126.9, 125.7, 125.3, 123.0, 122.2, 122.1, 120.8, 48.5, 45.9, 43.4, 35.7, 31.6, 31.3, 25.8, 25.4, 22.0.

**$^{19}F$ NMR (376 MHz, DMSO-$d_6$):** δ -60.78 (3F).

**LRMS-ESI (*m/z*):** $[M+H]^+$ 516.20; $[M-H]^-$ 514.10.

##### 2-((4-(Methylamino)-4-oxobutyl)amino)-3-(2-(2-oxopyrrolidin-3-yl)acetamido)-*N*-((*S*)-1-(4-(trifluoromethyl)phenyl)ethyl)benzamide:

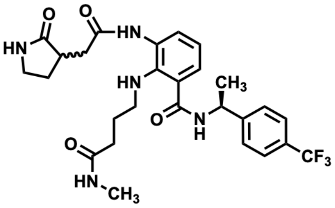


**Synthesized using General Experimental Procedure for Amide Coupling (C),** light red oil (32.0 mg, 27%).

**$^1H$ NMR (400 MHz, Methanol-$d_4$):** δ 7.65 (d, 2H), 7.59 (dd, $J$ = 8.5, 3.0 Hz, 2H), 7.46 (dd, $J$ = 7.8, 1.6 Hz, 1H), 7.39 (d, $J$ = 7.7 Hz, 1H), 6.94 (t, $J$ = 7.8 Hz, 1H), 5.24 (q, $J$ = 7.0 Hz, 1H), 3.47 – 3.32 (m, 2H), 3.02 – 2.75 (m, 2H), 2.66 (d, $J$ = 2.0 Hz, 3H), 2.65 – 2.51 (m, 1H), 2.48 – 2.31 (m, 1H), 2.09 (t, $J$ = 7.3 Hz, 2H), 2.02 – 1.87 (m, 1H), 1.74 – 1.59 (m, 2H), 1.57 (dd, $J$ = 7.1, 1.2 Hz, 3H).

**$^{19}F$ NMR (376 MHz, DMSO-$d_6$):** δ -63.87 (3F).

**LRMS-ESI (*m/z*):** $[M+H]^+$ 548.26.

##### 1-(4-(Methylamino)-4-oxobutyl)-2-((2-oxopyrrolidin-3-yl)methyl)-*N*-((*S*)-1-(4-(trifluoromethyl)phenyl)ethyl)-1*H*-benzo[*d*]imidazole-7-carboxamide:

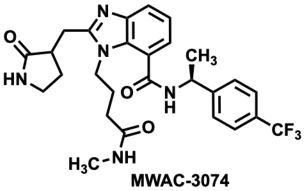


**MWAC-3074**

**Synthesized using General Experimental Procedure for Cyclization to form Benzimidazole using Acidic Condition (G),** white powder (11.0 mg, 29%).

**$^1H$ NMR (400 MHz, DMSO-$d_6$):** δ 9.24 (dd, $J$ = 7.9, 1.8 Hz, 1H), 7.76 – 7.64 (m, 7H), 7.28 (dd, $J$ = 7.4, 1.2 Hz, 1H), 7.21 (t, $J$ = 7.7 Hz, 1H), 5.25 (p, $J$ = 7.1 Hz,

1H), 4.26 – 4.07 (m, 2H), 3.25 – 3.17 (m, 3H), 3.02 – 2.90 (m, 1H), 2.87 – 2.76 (m, 1H), 2.54 (d, $J$ = 4.6 Hz, 3H), 2.39 – 2.27 (m, 1H), 1.93 – 1.83 (m, 2H), 1.82 – 1.74 (m, 1H), 1.73 – 1.56 (m, 2H), 1.49 (d, $J$ = 7.1 Hz, 3H).

**$^{13}C$ NMR (126 MHz, DMSO-$d_6$):** δ 177.5, 177.5, 171.2, 166.7, 154.8, 143.4, 130.7, 130.7, 127.5, 127.2, 126.9, 126.9, 125.7, 125.3, 123.0, 121.8, 121.8, 120.5, 120.4, 48.5, 43.4, 31.6, 31.6, 28.2, 27.8, 25.7, 25.3, 22.0.

**$^{19}F$ NMR (376 MHz, DMSO-$d_6$):** δ -60.78 (3F).

**LRMS-ESI (*m/z*):** $[M+H]^+$ 530.10; $[M-H]^-$ 528.30.

##### (*S*)-3-(2-(1*H*-Pyrazol-5-yl)acetamido)-2-((4-(methylamino)-4-oxobutyl)amino)-*N*-(1-(4-(trifluoromethyl)phenyl)ethyl)benzamide:

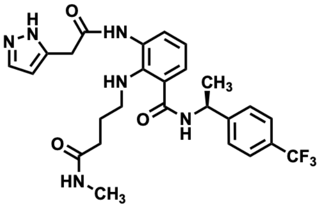


**Synthesized using General Experimental Procedure for Amide Coupling (C),** white solid (43.0 mg, 43%).

**$^{1}H$ NMR (400 MHz, Methanol-$d_4$):** δ 7.72 (dd, $J$ = 8.0, 1.5 Hz, 1H), 7.69 – 7.61 (m, 3H), 7.58 (d, $J$ = 8.2 Hz, 2H), 7.36 (dd, $J$ = 7.8, 1H), 6.98 (t, $J$ = 7.9 Hz, 1H), 6.33 (d, $J$ = 2.3 Hz, 1H), 5.22 (q, $J$ = 7.0 Hz, 1H), 3.83 (s, 2H), 2.71 (t, $J$ = 7.2 Hz, 2H), 2.67 (s, 3H), 2.01 (td, $J$ = 7.5, 2.4 Hz, 2H), 1.67 – 1.48 (m, 5H).

**$^{19}F$ NMR (376 MHz, Methanol-$d_4$):** δ -63.88 (3F).

**LRMS-ESI (*m/z*):** $[M+H]^+$ 531.12.

##### (*S*)-2-((1*H*-Pyrazol-5-yl)methyl)-1-(4-(methylamino)-4-oxobutyl)-*N*-(1-(4-(trifluoromethyl)phenyl)ethyl)-1*H*-benzo[*d*]imidazole-7-carboxamide:

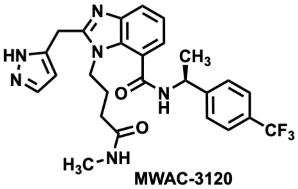


**MWAC-3120**

**Synthesized using General Experimental Procedure for Cyclization to form Benzimidazole using Acidic Condition (G),** white powder (26.0 mg, 63%).

**$^{1}H$ NMR (400 MHz, DMSO-$d_6$):** δ 12.61 (s, 1H), 9.24 (d, $J$ = 7.9 Hz, 1H), 7.75 – 7.63 (m, 6H), 7.58 (s, 1H), 7.29 (dd, $J$ = 7.4, 1.2 Hz, 1H), 7.22 (t, $J$ = 7.7 Hz, 1H), 6.09 (d, $J$ = 2.1 Hz, 1H), 5.24 (app p, $J$ = 7.2 Hz, 1H), 4.31 – 4.14 (m, 4H), 2.54 (d, $J$ = 4.6 Hz, 3H), 1.91 – 1.78 (m, 2H), 1.73 – 1.59 (m, 1H), 1.59 – 1.50 (m, 1H), 1.47 (d, $J$ = 7.0 Hz, 3H).

**$^{13}C$ NMR (126 MHz, DMSO-$d_6$):** δ 171.3, 166.6, 149.4, 143.5, 130.7, 128.4, 127.9, 127.5, 127.2, 126.9, 125.7, 125.3, 125.3, 125.2, 125.2, 123.0, 121.9, 120.6, 103.8, 69.7, 48.4, 43.7, 31.6, 25.7, 25.4, 22.0.

**$^{19}F$ NMR (376 MHz, DMSO-$d_6$):** δ -60.79 (3F).

**LRMS-ESI (*m/z*):** $[M+H]^+$ 513.35; $[M-H]^-$ 511.15.

**(*S*)-3-(2-(2*H*-1,2,3-Triazol-4-yl)acetamido)-2-((4-(methylamino)-4-oxobutyl)amino)-*N*-(1-(4-(trifluoromethyl)phenyl)ethyl)benzamide:**

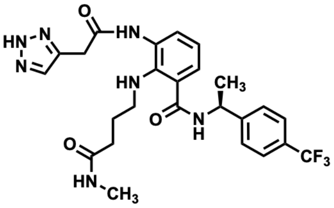


**Synthesized using General Experimental Procedure for Amide Coupling (C),** white solid (46.0 mg, 73%).

**$^{1}H$ NMR (400 MHz, Methanol-$d_4$):** δ 7.79 (s, 1H), 7.71 – 7.61 (m, 3H), 7.58 (d, *J* = 8.3 Hz, 2H), 7.38 (d, *J* = 7.8, Hz, 1H), 6.96 (t, *J* = 7.9, 1H), 5.23 (q, *J* = 7.0 Hz, 1H), 3.94 (s, 2H), 2.80 (t, *J* = 7.1 Hz, 2H), 2.67 (s, 3H), 2.16 – 1.93 (m, 2H), 1.62 (q, *J* = 7.2 Hz, 2H), 1.56 (d, *J* = 7.1 Hz, 3H).

**$^{19}F$ NMR (376 MHz, Methanol-$d_4$):** δ -63.85 (3F).

**LRMS-ESI (*m/z*):** $[M+H]^{+}$ 532.35; $[M-H]^{-}$ 530.20.

**(*S*)-2-((2*H*-1,2,3-Triazol-4-yl)methyl)-1-(4-(methylamino)-4-oxobutyl)-*N*-(1-(4-(trifluoromethyl)phenyl)ethyl)-1*H*-benzo[*d*]imidazole-7-carboxamide:**

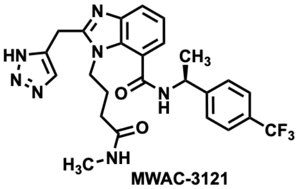


**MWAC-3121**

**Synthesized using General Experimental Procedure for Cyclization to form Benzimidazole using Acidic Condition (G),** white powder (29.0 mg, 75%).

**$^{1}H$ NMR (400 MHz, DMSO-$d_6$):** δ 14.86 (s, 1H), 9.25 (d, *J* = 7.9 Hz, 1H), 7.76 – 7.63 (m, 7H), 7.31 (dd, *J* = 7.4, 1.2 Hz, 1H), 7.22 (t, *J* = 7.7 Hz, 1H), 5.25 (app p, *J* = 7.2 Hz, 1H), 4.37 (s, 2H), 4.33 – 4.16 (m, 2H), 2.55 (d, *J* = 4.6 Hz, 3H), 1.92 – 1.81 (m, 2H), 1.73 – 1.53 (m, 2H), 1.48 (d, *J* = 7.0 Hz, 3H).

**$^{13}C$ NMR (126 MHz, DMSO-$d_6$):** δ 171.33, 166.62, 153.4, 149.4, 143.4, 130.6, 127.6, 127.2, 126.9, 125.7, 125.3, 125.2, 125.2, 123.0, 122.1, 122.0, 120.7, 120.6, 69.7, 48.5, 43.7, 31.4, 25.7, 25.4, 22.0.

**$^{19}F$ NMR (376 MHz, DMSO-$d_6$):** δ -60.78 (3F).

**LRMS-ESI (m/z):** $[M+H]^{+}$ 514.35; $[M-H]^{-}$ 512.15.

***tert*-Butyl (*S*)-(5-((2-((4-(methylamino)-4-oxobutyl)amino)-3-((1-(4-(trifluoromethyl)phenyl)ethyl)carbamoyl)phenyl)carbamoyl)pyridin-3-yl)carbamate:**

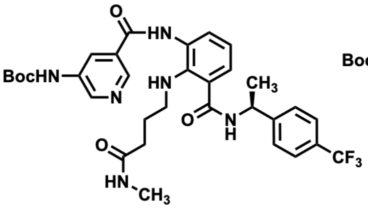


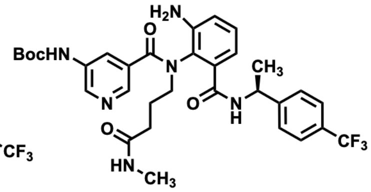


**Synthesized using General Experimental Procedure for Amide Coupling (C),** white solid (63.0 mg, 59%). *mixture of regioisomers.*

**$^{1}H$ NMR (400 MHz, $CDCl_3$):** *mixture of regioisomers* δ 8.39 (dd, *J* = 15.4, 2.2 Hz, 1H), 7.89 (s, 1H), 7.78 – 7.63 (m, 1H), 7.62 – 7.55 (m, 3H), 7.45 (dd, *J* = 10.8, 8.1 Hz, 2H), 7.42 – 7.30 (m, 1H), 7.02 (t, *J* = 7.9 Hz, 1H), 6.73 – 6.66 (m, 2H), 6.45 – 6.26 (m, 1H), 5.38 – 5.29 (m, 1H), 5.27 – 5.16 (m, 1H), 4.22 (s, 1H), 3.98 – 3.85 (m, 1H), 3.74 – 3.54 (m, 1H), 2.84 – 2.63 (m, 3H), 2.00 – 1.84 (m, 2H), 1.71 – 1.60 (m, 2H), 1.55 (d, *J* = 3.0 Hz, 3H), 1.46 (s, 9H).

**$^{19}F$ NMR (376 MHz, $CDCl_3$):** δ -62.48 (3F).

**LRMS-ESI (*m/z*):** $[M+H]^+$ 643.45; $[M-H]^-$ 641.20.

#### (*S*)-2-(5-Aminopyridin-3-yl)-1-(4-(methylamino)-4-oxobutyl)-*N*-(1-(4-(trifluoromethyl)phenyl)ethyl)-1*H*-benzo[*d*]imidazole-7-carboxamide:

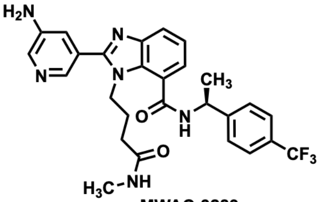


**MWAC-3289**

**General Experimental Procedure for Cyclization to form Benzimidazole using Acidic Condition (G) followed by deprotection of Boc group using TFA,** white powder (10.0 mg, 20%).

**$^1H$ NMR (400 MHz, DMSO-$d_6$):** δ 9.33 (d, $J$ = 7.8 Hz, 1H), 8.07 (d, $J$ = 2.6 Hz, 1H), 8.02 (d, $J$ = 1.9 Hz, 1H), 7.82 (dd, $J$ = 8.0, 1.2 Hz, 1H), 7.72 (d, $J$ = 8.5 Hz, 2H), 7.68 (d, $J$ = 8.3 Hz, 2H), 7.57 (q, $J$ = 4.6 Hz, 1H), 7.43 (dd, $J$ = 7.4, 1.2 Hz, 1H), 7.33 (t, $J$ = 7.7 Hz, 1H), 7.21 (t, $J$ = 2.3 Hz, 1H), 5.58 (s, 2H), 5.34 – 5.21 (m, 1H), 4.33 – 4.25 (m, 2H), 2.44 (d, $J$ = 4.5 Hz, 3H), 1.73 – 1.56 (m, 4H), 1.50 (d, $J$ = 7.1 Hz, 3H).

**$^{13}C$ NMR (126 MHz, DMSO-$d_6$):** δ 171.4, 166.9, 153.56, 149.8, 145.0, 144.4, 137.7, 137.3, 131.5, 128.0, 127.7, 126.6, 126.1, 125.8, 125.7, 125.7, 123.4, 123.4, 123.1, 121.9, 120.6, 49.0, 45.3, 31.9, 26.2, 25.7, 22.5.

**$^{19}F$ NMR (376 MHz, DMSO-$d_6$):** δ -60.79 (3F).

**LRMS-ESI (m/z):** $[M+H]^+$ 525.70; $[M-H]^-$ 523.20.

#### *tert*-Butyl (*S*)-methyl(5-((2-((4-(methylamino)-4-oxobutyl)amino)-3-((1-(4-(trifluoromethyl)phenyl)ethyl)carbamoyl)phenyl)carbamoyl)pyridin-3-yl)carbamate:

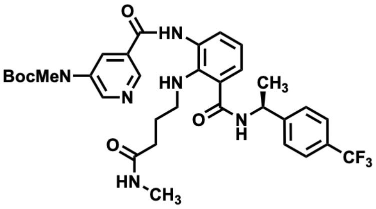


**Synthesized using General Experimental Procedure for Amide Coupling (C),** white solid (57.0 mg, 67%).

**$^1H$ NMR (400 MHz, DMSO-$d_6$)**: δ 9.96 (s, 1H), 9.05 (d, $J$ = 7.6 Hz, 1H), 8.90 (s, 1H), 8.73 (d, $J$ = 2.4 Hz, 1H), 8.22 (s, 1H), 7.71 (d, $J$ = 8.3 Hz, 3H), 7.62 (d, $J$ = 8.2 Hz, 2H), 7.45 (dd, $J$ = 7.7, 1.4 Hz, 1H), 7.39 (d, $J$ = 8.2 Hz, 1H), 6.87 (t, $J$ = 7.8 Hz, 1H), 6.08 (t, $J$ = 6.0 Hz, 1H), 5.18 (app p, $J$ = 7.0 Hz, 1H), 3.28 (s, 3H), 2.92 (m, $J$ = 7.1 Hz, 2H), 2.45 (d, $J$ = 4.6 Hz, 3H), 1.93 (t, $J$ = 7.4 Hz, 2H), 1.64 – 1.51 (m, 2H), 1.49 (d, $J$ = 7.1 Hz, 3H), 1.42 (s, 9H).

**$^{19}F$ NMR (376 MHz DMSO-$d_6$):** δ -60.76 (3F).

**LRMS-ESI (*m/z*):** $[M+H]^+$ 657.45; $[M-H]^-$ 655.20.

#### (*S*)-1-(4-(Methylamino)-4-oxobutyl)-2-(5-(methylamino)pyridin-3-yl)-*N*-(1-(4-(trifluoromethyl)phenyl)ethyl)-1*H*-benzo[*d*]imidazole-7-carboxamide:

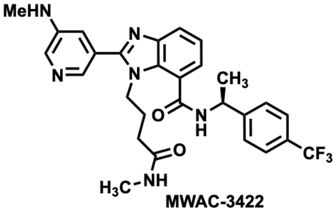


**MWAC-3422**

**General Experimental Procedure for Cyclization to form Benzimidazole using Acidic Condition (G), followed by deprotection of Boc group using TFA,** white powder (32.0 mg, 84%).

**$^{1}H$ NMR (400 MHz, $DMSO\text{-}d_6$):** δ 9.33 (d, *J* = 7.8 Hz, 1H), 8.09 (d, *J* = 2.7 Hz, 1H), 8.02 (d, *J* = 1.7 Hz, 1H), 7.87 – 7.80 (m, 1H), 7.76 – 7.65 (m, 4H), 7.54 (d, *J* = 4.6 Hz, 1H), 7.46 – 7.40 (m, 1H), 7.33 (t, *J* = 7.7 Hz, 1H), 7.14 – 7.08 (m, 1H), 6.19 (q, *J* = 4.9 Hz, 1H), 5.27 (app p, *J* = 7.0 Hz, 1H), 4.30 (d, *J* = 6.7 Hz, 2H), 2.76 (d, *J* = 5.0 Hz, 3H), 2.42 (d, *J* = 4.6 Hz, 3H), 1.75 – 1.54 (m, 4H), 1.50 (d, *J* = 7.1 Hz, 3H).

**$^{13}C$ NMR (126 MHz, $DMSO\text{-}d_6$):** δ 170.8, 166.4, 153.2, 149.4, 149.4, 145.4, 143.9, 136.4, 136.0, 131.1, 127.6, 127.2, 126.9, 126.3, 125.7, 125.2, 123.0, 122.9, 122.6, 121.4, 117.2, 48.5, 44.9, 31.4, 29.2, 25.7, 25.2, 22.0.

**$^{19}F$ NMR (376 MHz, $DMSO\text{-}d_6$):** δ -60.79 (3F).

**LRMS-ESI (m/z):** $[M+H]^{+}$ 539.40; $[M-H]^{-}$ 537.20.

### 6. Structure-Activity Relationships for 4-Benzimidazole (Back Pocket) Modifications:

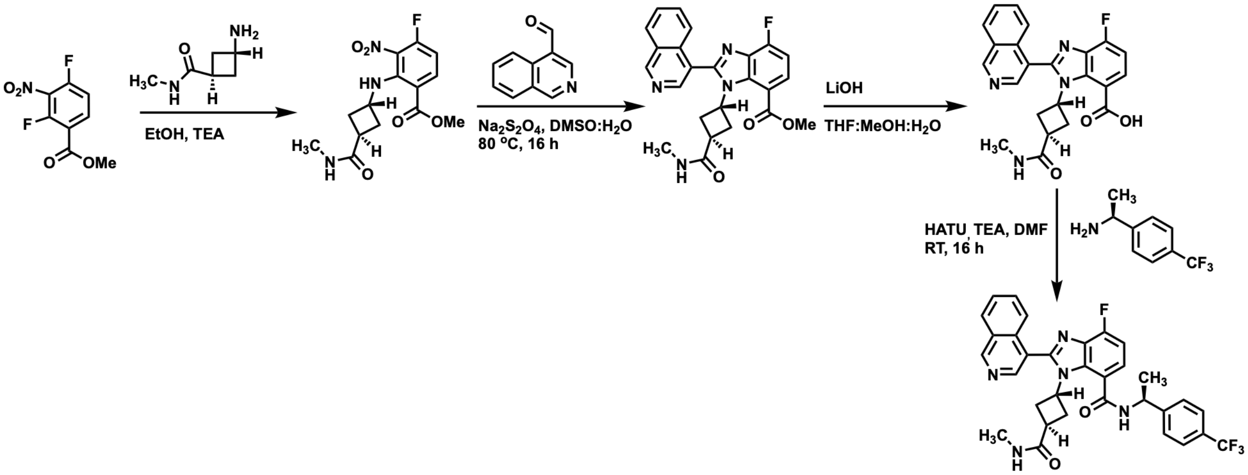


***Scheme 4a. Synthesis of 4-benzimidazole modifications (back pocket)***

#### methyl 4-fluoro-2-(((1*r*,3*r*)-3-(methylcarbamoyl)cyclobutyl)amino)-3-nitrobenzoate:

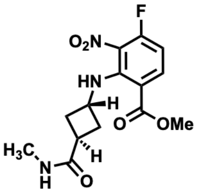


**Synthesized using General Experimental Procedure for SNAr Reaction (A),** yellow solid (59.0 mg, 59%).

**$^{1}H$ NMR (400 MHz, $CDCl_3$):** δ 8.79 (d, *J* = 6.6 Hz, 1H), 8.04 (dd, *J* = 9.0, 6.3 Hz, 1H), 6.42 (t, *J* = 9.0 Hz, 1H), 5.49 (s, 1H), 4.12 – 3.93 (m, 1H), 3.88 (s, 3H), 3.01 – 2.89 (m, 1H), 2.81 (d, *J* = 4.9 Hz, 3H), 2.72 – 2.61 (m, 2H), 2.23 – 2.10 (m, 2H).

**$^{19}F$ NMR (376 MHz, $CDCl_3$):** δ -113.19 (1F).

##### Methyl 4-fluoro-2-(isoquinolin-4-yl)-1-((1*r*,3*r*)-3-(methylcarbamoyl)cyclobutyl)-1*H*-benzo[*d*]imidazole-7-carboxylate:

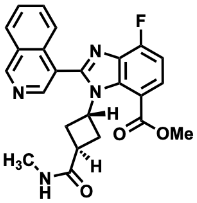


**Synthesized using General Experimental Procedure for Reduction and Cyclization to form Benzimidazole (B),** white powder (73.0 mg, 65%).

**$^{1}H$ NMR (400 MHz, $CDCl_3$):** δ 9.32 (s, 1H), 8.74 (s, 1H), 8.20 (dd, *J* = 8.6, 1.1 Hz, 1H), 8.05 (d, *J* = 8.2 Hz, 1H), 7.85 – 7.75 (m, 2H), 7.74 – 7.65 (m, 1H), 7.06 (dd, *J* = 9.4, 8.5 Hz, 1H), 5.59 – 5.43 (m, 2H), 4.07 (s, 3H), 2.67 (d, *J* = 4.8 Hz, 3H), 2.43 – 2.30 (m, 1H), 2.17 – 2.07 (m, 2H), 2.05 – 1.86 (m, 2H).

**$^{19}F$ NMR (376 MHz, $CDCl_3$):** δ -120.41 (1F).

**LRMS-ESI (*m/z*):** $[M+H]^+$ 433.50.

##### 4-Fluoro-2-(isoquinolin-4-yl)-1-((1*r*,3*r*)-3-(methylcarbamoyl)cyclobutyl)-1*H*-benzo[*d*]imidazole-7-carboxylic acid:

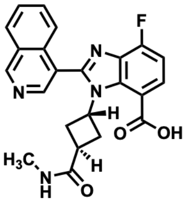


**General Experimental Procedure for Hydrolysis of Methyl Ester to Acid (F),** white powder (56.0 mg, 89%).

**$^{1}H$ NMR (400 MHz, Methanol-$d_4$):** δ 9.44 (s, 1H), 8.78 (s, 1H), 8.31 – 8.23 (m, 1H), 8.10 (dd, *J* = 8.4, 1.0 Hz, 1H), 7.93 (d, *J* = 8.3 Hz, 1H), 7.89 – 7.72 (m, 2H), 7.15 (dd, *J* = 9.8, 8.5 Hz, 1H), 5.54 (q, *J* = 8.0 Hz, 1H), 2.58 (s, 3H), 2.56 (s, 1H), 2.35 – 1.79 (m, 4H).

**$^{19}F$ NMR (376 MHz, Methanol-$d_4$):** δ -123.95 (1F).

**LRMS-ESI (*m/z*):** $[M+H]^+$ 419.10; $[M-H^-]^-$ 417.22.

##### 4-Fluoro-2-(isoquinolin-4-yl)-1-((1*r*,3*S*)-3-(methylcarbamoyl)cyclobutyl)-*N*-((*S*)-1-((trifluoromethyl)phenyl)ethyl)-1*H*-benzo[*d*]imidazole-7-carboxamide:

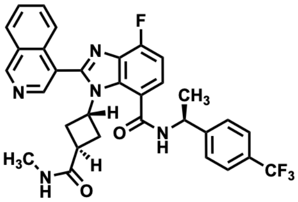


**MWAC-3075**

**Synthesized using General Experimental Procedure for Amide Coupling (C),** white powder (36.0 mg, 85%).

**$^{1}H$ NMR (400 MHz, DMSO-$d_6$):** δ 9.52 (s, 1H), 9.19 (s, 1H), 8.75 (s, 1H), 8.31 (d, *J* = 8.2 Hz, 1H), 8.18 – 8.12 (m, 1H), 7.92 (d, *J* = 8.4 Hz, 1H), 7.83 (d, *J* = 8.0 Hz, 1H), 7.72 (d, *J* = 8.1 Hz, 2H), 7.64 (d, *J* = 8.1 Hz, 2H), 7.54 – 7.43 (m, 2H), 7.21 (dd, *J* = 10.2, 8.3 Hz, 1H), 5.28 – 5.17 (m, 2H), 2.46 (d, *J* = 4.6 Hz, 3H), 2.44 – 2.36 (m, 1H), 2.21 – 1.80 (m, 4H), 1.58 (d, *J* = 7.0 Hz, 3H).

**$^{13}C$ NMR (126 MHz, DMSO-$d_6$):** δ 173.7, 165.8, 155.5, 154.4, 153.0, 151.1, 149.3, 144.3, 132.5, 132.3, 132.1, 128.3, 128.2, 127.5, 127.2, 126.9, 125.7, 125.3, 125.3, 125.2, 125.2, 124.1, 123.0, 119.9, 107.1, 107.0, 51.7, 48.7, 36.0, 32.4, 25.4, 21.7.

**$^{19}F$ NMR (376 MHz, DMSO-$d_6$):** δ -60.78, -125.58.

**LRMS-ESI (*m/z*):** $[M+H]^+$ 589.95; $[M-H^-]^-$ 588.30.

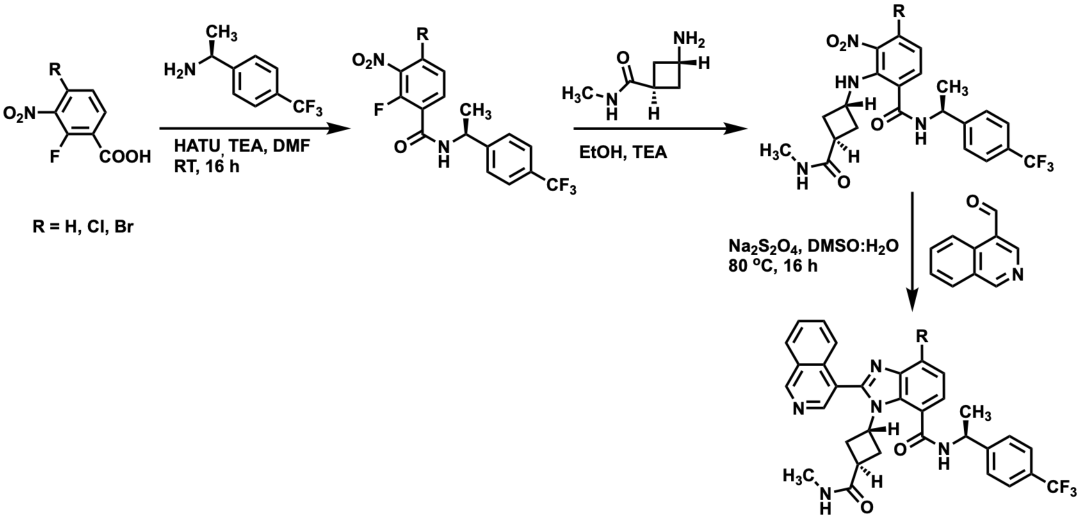


***Scheme 4b. Synthesis of 4-benzimidazole modifications (back pocket; part 2)***

**2-(Isoquinolin-4-yl)-1-((1*r*,3*S*)-3-(methylcarbamoyl)cyclobutyl)-*N*-((*S*)-1-(4-(trifluoromethyl)phenyl)ethyl)-1*H*-benzo[*d*]imidazole-7-carboxamide:**

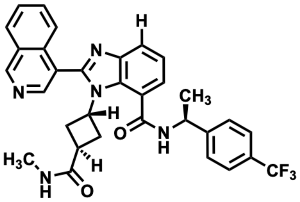


**MWAC-1871**

The synthesis was prepared as previously reported. Characterization data agree with previous reports.[4]

**(*S*)-4-Chloro-2-fluoro-3-nitro-*N*-(1-(4-(trifluoromethyl)phenyl)ethyl)benzamide:**

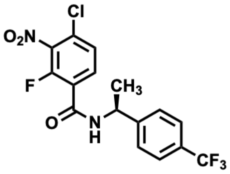


**Synthesized using General Experimental Procedure for Amide Coupling (C),** white powder (299 mg, 84%).

**$^1H$ NMR (400 MHz, $CDCl_3$):** δ 8.16 (dd, $J$ = 8.7, 7.9 Hz, 1H), 7.62 (d, $J$ = 8.1 Hz, 2H), 7.51 – 7.40 (m, 3H), 6.79 (app t, $J$ = 9.0 Hz, 1H), 5.34 (p, $J$ = 2.0 Hz, 1H), 1.62 (d, $J$ = 7.0 Hz, 3H).

**$^{19}F$ NMR (376 MHz, $CDCl_3$):** δ 62.59 (3F), 122.79 (1F).

**LRMS-ESI (*m/z*):** $[M+H]^+$ 391.0; $[M-H]^-$ 389.0.

##### 4-Chloro-2-(((*trans*)-3-(methylcarbamoyl)cyclobutyl)amino)-3-nitro-*N*-((*S*)-1-(4-(trifluoromethyl)phenyl)ethyl)benzamide:

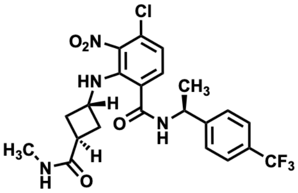


**Synthesized using General Experimental Procedure for SNAr Reaction (A),** orange powder (121 mg, 95%).

**$^1H$ NMR (400 MHz, $CDCl_3$):** δ 7.62 (d, *J* = 8.2 Hz, 2H), 7.52 (d, *J* = 8.5 Hz, 1H), 7.49 (d, *J* = 8.1 Hz, 2H), 7.24 (d, *J* = 13.9 Hz, 1H), 7.02 (d, *J* = 7.3 Hz, 1H), 6.82 (d, *J* = 8.4 Hz, 1H), 5.37 (s, 1H), 5.28 (p, *J* = 7.0 Hz, 1H), 3.93 (m, 1H), 2.86 – 2.80 (m, 1H), 2.79 (d, *J* = 4.8 Hz, 3H), 2.55 – 2.44 (m, 2H), 2.10 – 1.97 (m, 2H), 1.61 (d, *J* = 7.0 Hz, 3H).

**$^{19}F$ NMR (376 MHz, $CDCl_3$):** δ 62.52 (3F).

**LRMS-ESI (*m/z*):** $[M+H]^+$ 498.9; $[M-H]^-$ 497.1.

##### 4-Chloro-2-(isoquinolin-4-yl)-1-((*trans*)-3-(methylcarbamoyl)cyclobutyl)-*N*-((*S*)-1-(4-(trifluoromethyl)phenyl)ethyl)-1*H*-benzo[*d*]imidazole-7-carboxamide:

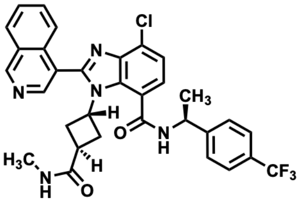


**MWAC-2522**

**Synthesized using General Experimental Procedure for Reduction and Cyclization to form Benzimidazole (B),** white powder (33.0 mg, 54%).

**$^1H$ NMR (400 MHz, DMSO-$d_6$):** δ 9.53 (s, 1H), 9.23 (app d, *J* = 7.7 Hz, 1H), 8.76 (s, 1H), 8.31 (d, *J* = 8.2 Hz, 1H), 8.13 (d, *J* = 8.5 Hz, 1H), 7.93 (t, *J* = 8.4 Hz, 1H), 7.83 (t, *J* = 8.1 Hz, 1H), 7.72 (d, *J* = 8.2 Hz, 2H), 7.64 (d, *J* = 8.1 Hz, 2H), 7.55 – 7.45 (m, 3H), 5.30 –.5.19 (m, 2H), 2.47 (d, *J* = 4.5 Hz, 3H), 2.44 – 2.36 (m, 1H), 2.22 – 1.79 (m, 4H), 1.59 (d, *J* = 7.1 Hz, 3H).

**$^{13}C$ NMR (126 MHz, DMSO-$d_6$):** δ 173.7, 165.8, 154.4, 151.4, 149.2, 144.3, 140.9, 132.1, 128.3, 128.2, 127.6, 127.3, 126.9, 125.6, 125.5, 125.3, 125.3, 125.2, 125.2, 124.1, 124.0, 122.9, 122.2, 121.4, 51.7, 48.7, 32.4, 25.4, 21.7.

**$^{19}F$ NMR (376 MHz, DMSO-$d_6$):** δ 60.78 (3F).

**LRMS-ESI (*m/z*):** $[M+H]^+$ 606.0; $[M-H]^-$ 604.3.

##### (*S*)-4-Bromo-2-fluoro-3-nitro-*N*-(1-(4-(trifluoromethyl)phenyl)ethyl)benzamide:

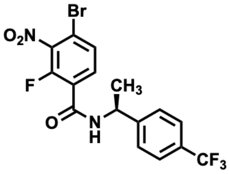


**Synthesized using General Experimental Procedure for Amide Coupling (C),** white powder (468 mg, 81%).

**$^1H$ NMR (400 MHz, $CDCl_3$):** δ 8.07 (dd, *J* = 8.6, 7.8 Hz, 1H), 7.66 – 7.56 (m, 3H), 7.48 (d, *J* = 8.1 Hz, 2H), 6.83 – 6.75 (m, 1H), 5.33 (p, *J* = 1.9 Hz, 1H), 1.62 (d, *J* = 6.9 Hz, 3H).

**$^{19}F$ NMR (376 MHz, $CDCl_3$):** δ 62.59 (3F), 122.57 (1F).

**LRMS-ESI (*m/z*):** $[M+H]^+$ 436.9; $[M-H]^-$ 435.0.

##### 4-Bromo-2-(((*trans*)-3-(methylcarbamoyl)cyclobutyl)amino)-3-nitro-*N*-((*S*)-1-(4-(trifluoromethyl)phenyl)ethyl)benzamide:

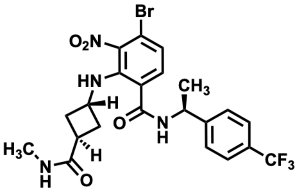


**Synthesized using General Experimental Procedure for SNAr Reaction (A),** Orange powder (308 mg, 82%).

**$^1H$ NMR (400 MHz, $CDCl_3$):** δ 7.62 (d, *J* = 8.1 Hz, 2H), 7.49 (d, *J* = 8.1 Hz, 2H), 7.45 (d, *J* = 8.4 Hz, 1H), 7.08 (d, *J* = 7.7 Hz, 2H), 7.01 (d, *J* = 8.4 Hz, 1H), 5.37 (s, 1H), 5.27 (p, *J* = 7.0 Hz, 1H), 3.99 – 3.85 (m, 1H), 2.90 – 2.79 (m,4H), 2.58 – 2.41 (m, 2H), 2.08 – 1.95 (m, 2H), 1.60 (d, *J* = 7.0 Hz, 3H).

**$^{19}F$ NMR (376 MHz, $CDCl_3$):** δ 62.51 (3F).

**LRMS-ESI (*m/z*):** $[M+H]^+$ 544.8; $[M-H]^-$ 542.1.

##### 4-Bromo-2-(isoquinolin-4-yl)-1-((*trans*)-3-(methylcarbamoyl)cyclobutyl)-*N*-((*S*)-1-(4-(trifluoromethyl)phenyl)ethyl)-1*H*-benzo[*d*]imidazole-7-carboxamide:

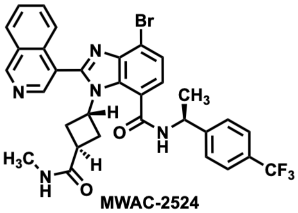


**MWAC-2524**

**Synthesized using General Experimental Procedure for Reduction and Cyclization to form Benzimidazole (B),** white powder (48.0 mg, 80%).

**$^1H$ NMR (400 MHz, DMSO-$d_6$):** δ 9.53 (s, 1H), 9.23 (d, *J* = 7.8 Hz, 1H), 8.76 (s, 1H), 8.31 (d, *J* = 8.0 Hz, 1H), 8.13 (d, *J* = 8.4 Hz, 1H), 7.92 (t, *J* = 8.4 Hz, 1H), 7.83 (t, *J* = 8.0 Hz, 1H), 7.72 (d, *J* = 8.2 Hz, 2H), 7.67 – 7.58 (m, 3H), 7.50 (br q, *J* = 4.6 Hz, 1H), 7.38 (d, *J* = 8.0 Hz, 1H), 5.23 (p, *J* = 6.7 Hz, 2H), 2.46 (d, *J* = 4.5 Hz, 3H), 2.44 – 2.39 (m, 1H), 2.22 – 1.78 (m, 4H), 1.59 (d, *J* = 7.0 Hz, 3H).

**$^{13}C$ NMR (126 MHz, DMSO-$d_6$):** δ 173.7, 165.9, 154.4, 151.3, 149.2, 144.3, 142.3, 132.1, 128.3, 128.2, 127.6, 127.3, 126.9, 125.6, 125.3, 125.2, 125.2, 124.5, 124.3, 124.1, 122.9, 122.7, 114.9, 51.8, 48.7, 32.4, 25.4, 21.7.

**$^{19}F$ NMR (376 MHz, DMSO-$d_6$):** δ 60.76 (3F).

**LRMS-ESI (*m/z*):** $[M+H]^+$ 650.0; $[M-H]^-$ 648.1.

##### 2-(Isoquinolin-4-yl)-1-((1*r*,3*S*)-3-(methylcarbamoyl)cyclobutyl)-*N*-((*S*)-1-(4-(trifluoromethyl)phenyl)ethyl)-1*H*-benzo[*d*]imidazole-4-*d*-7-carboxamide:

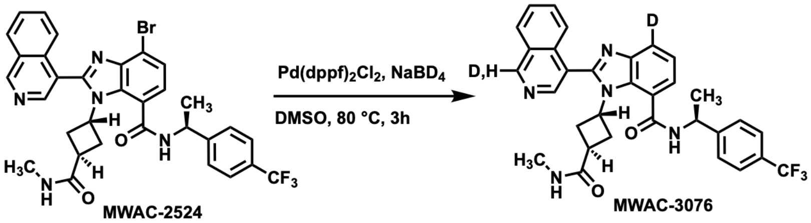


To a degassed solution of **MWAC-2524** (20.0 mg, 0.031 mmol) in DMSO (0.31 mL) was added 1,1'-*bis*(diphenylphosphino)ferrocene-palladium(II) dichloride (2.20 mg, 0.003 mmol). The mixture was degassed again and heated to 40°C for 15min. A solution of sodium tetrahydroborate-$d_4$ (2.60 mg, 0.062 mmol) in DMSO (0.1 mL) was added and the mixture stirred at 80°C for 3h. The mixture was cooled, quenched with a saturated aqueous $NH_4Cl$ solution and extracted with DCM (3 X 20 mL). The combined organic layers were washed with water (20 mL) and brine (20 mL), dried over $Na_2SO_4$ and evaporated under vacuum. The crude product was purified using reverse-phase chromatography ($H_2O$:$CH_3CN$) to afford 2-(isoquinolin-4-yl)-1-((1*r*,3*S*)-3-(methylcarbamoyl)cyclobutyl)-*N*-((*S*)-1-(4-(trifluoromethyl)phenyl)ethyl)-1*H*-benzo[*d*]imidazole-4-d-7-carboxamide (7.0 mg, 40%) as a white powder.

*Note: $^1H$ NMR shows a 67% extra deuterium incorporation on position 1 of the isoquinoline ring.*

**$^1H$ NMR (400 MHz, DMSO-$d_6$):** δ 9.51 (*partially deuterated*, s, 0.33H), 9.19 (d, $J$ = 7.7 Hz, 1H), 8.73 (s, 1H), 8.30 (dd, $J$ = 8.1, 1.2 Hz, 1H), 8.16 (d, $J$ = 8.4 Hz, 1H), 7.95 – 7.86 (m, 1H), 7.82 (d, $J$ = 8.1 Hz, 1H), 7.72 (d, $J$ = 8.2 Hz, 2H), 7.65 (d, $J$ = 8.1 Hz, 2H), 7.50 (q, $J$ = 4.5 Hz, 1H), 7.46 (d, $J$ = 7.4 Hz, 1H), 7.40 – 7.30 (m, 1H), 5.30 – 5.18 (m, 2H), 2.47 (d, $J$ = 4.6 Hz, 3H), 2.43 – 2.39 (m, 1H), 2.14 – 1.76 (m, 4H), 1.59 (d, $J$ = 7.0 Hz, 3H).

**$^{13}C$ NMR (126 MHz, DMSO-$d_6$):** δ 173.8, 166.6, 154.1, 150.6, 149.4, 144.1, 144.1, 131.9, 128.2, 128.1, 127.5, 127.2, 126.9, 125.7, 125.3, 125.2, 125.2, 124.3, 123.3, 123.1, 123.0, 121.5, 51.3, 48.6, 40.1, 39.9, 32.4, 25.4, 21.8.

**$^{19}F$ NMR (376 MHz, DMSO-$d_6$):** δ -60.77 (3F).

**LRMS-ESI (*m/z*):** $[M+H]^+$ 573.20; $[M-H^-]^-$ 571.30.

#### 4-Methyl-2-(((*trans*)-3-(methylcarbamoyl)cyclobutyl)amino)-3-nitro-*N*-((*S*)-1-(4-(trifluoromethyl)phenyl)ethyl)benzamide:

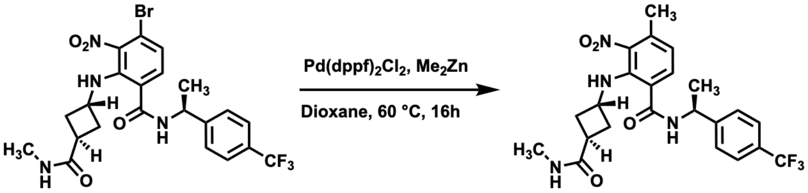


To a degassed solution of 4-bromo-2-(((*trans*)-3-(methylcarbamoyl)cyclobutyl)amino)-3-nitro-*N*-((*S*)-1-(4-(trifluoromethyl)phenyl)ethyl)benzamide (70.0 mg, 0.129 mmol) in dioxane (1.30 mL) was added 1,1'-*bis*(diphenylphosphino)ferrocene-palladium(II) dichloride (10.0 mg, 0.130 mmol). The mixture was degassed again and heated to 40°C. 2M dimethylzinc solution (0.130 mL, 0.258 mmol) in toluene was added dropwise and the mixture heated to 60°C for 16h. The reaction was cooled, quenched with MeOH (0.2 mL), then with sat. $NH_4Cl$ and extracted with EtOAc (3 X 30 mL). The combined organic phases were washed with water (30 mL) and brine (30 mL), dried over $Na_2SO_4$ and evaporated under vacuum. The crude product was purified using column chromatography (Hex : EtOAc eluant) to afford 4-methyl-2-(((*trans*)-3-(methylcarbamoyl)cyclobutyl)amino)-3-nitro-*N*-((*S*)-1-(4-(trifluoromethyl)phenyl)ethyl)benzamide (39.0 mg, 63%) as an orange powder.

**$^1H$ NMR (400 MHz, DMSO-$d_6$):** δ 9.04 (d, *J* = 7.4 Hz, 1H), 7.79 (d, *J* = 7.8 Hz, 1H), 7.76 – 7.61 (m, 6H), 6.77 (d, *J* = 7.9 Hz, 1H), 5.19 (q, *J* = 7.1 Hz, 1H), 3.81-3.71 (m, 1H), 2.85-2.76 (m, 1H), 2.55 (d, *J* = 4.6 Hz, 3H), 2.36 – 2.24 (m, 2H), 2.19 (s, 3H), 1.96 – 1.82 (m, 2H), 1.49 (d, *J* = 7.1 Hz, 3H).

**$^{19}F$ NMR (376 MHz, DMSO-$d_6$):** δ 60.78 (3F).

**LRMS-ESI (*m/z*):** $[M+H]^+$ 479.2; $[M-H]^-$ 477.1.

##### 4-Methyl-2-(isoquinolin-4-yl)-1-((*trans*)-3-(methylcarbamoyl)cyclobutyl)-*N*-((*S*)-1-(4-(trifluoromethyl)phenyl)ethyl)-1*H*-benzo[*d*]imidazole-7-carboxamide:

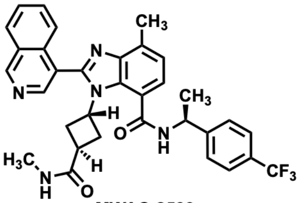


MWAC-2533

**Synthesized using General Experimental Procedure for Reduction and Cyclization to form Benzimidazole (B),** white powder (35.0 mg, 57%).

**$^1H$ NMR (400 MHz, DMSO-$d_6$):** δ 9.50 (s, 1H), 9.10 (d, *J* = 7.8 Hz, 1H), 8.73 (s, 1H), 8.30 (d, *J* = 8.1 Hz, 1H), 8.14 (d, *J* = 8.3 Hz, 1H), 7.90 (t, *J* = 8.4 Hz, 1H), 7.81 (t, *J* = 8.1 Hz, 1H), 7.72 (d, *J* = 8.2 Hz, 2H), 7.64 (d, *J* = 8.1 Hz, 2H), 7.49 (br q, *J* = 4.5 Hz, 1H), 7.37 (d, *J* = 7.5 Hz, 1H), 7.17 (dd, *J* = 7.5, 1.0 Hz, 1H), 5.23 (p, *J* = 7.2 Hz, 2H), 2.63 (s, 3H), 2.46 (d, *J* = 4.5 Hz, 3H), 2.43 – 2.36 (m, 1H), 2.12 – 1.81 (m, 4H), 1.58 (d, *J* = 7.0 Hz, 3H).

**$^{13}C$ NMR (126 MHz, DMSO-$d_6$):** δ 173.8, 166.7, 154.0, 149.7, 149.5, 144.1, 143.3, 133.3, 131.9, 131.7, 128.2, 128.1, 127.6, 127.5, 127.2, 126.9, 125.7, 125.2, 125.2, 124.2, 123.3, 123.0, 121.6, 120.8, 51.3, 48.6, 32.4, 25.4, 21.8, 16.5.

**$^{19}F$ NMR (376 MHz, DMSO-$d_6$):** δ 60.76 (3F).

**LRMS-ESI (*m/z*):** $[M+H]^+$ 586.0; $[M-H]^-$ 584.2.

##### 4-Cyano-2-(((*trans*)-3-(methylcarbamoyl)cyclobutyl)amino)-3-nitro-*N*-((*S*)-1-(4-(trifluoromethyl)phenyl)ethyl)benzamide:

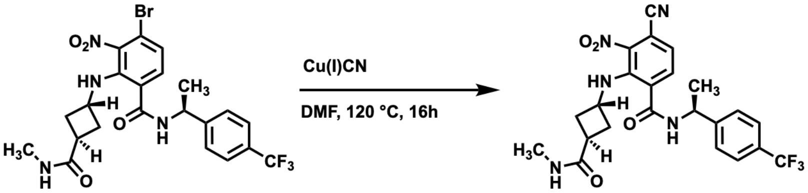


A solution of 4-bromo-2-(((*trans*)-3-(methylcarbamoyl)cyclobutyl)amino)-3-nitro-*N*-((*S*)-1-(4-(trifluoromethyl)phenyl)ethyl)benzamide (30.0 mg, 0.055 mmol) and cuprous cyanide (20.0 mg, 0.221 mmol) in DMF (0.5 mL) was heated at 120°C for 16h. After cooling, the mixture was quenched with water and extracted EtOAc (2 X 30 mL). The combined organic phases were washed with water (30 mL) and brine (30 mL), dried over $Na_2SO_4$ and evaporated under vacuum. The crude product was purified using column chromatography using (Hex:EtOAc) as eluent mixture to afford 4-cyano-2-(((*trans*)-3-(methylcarbamoyl)cyclobutyl)amino)-3-nitro-*N*-((*S*)-1-(4-(trifluoromethyl)phenyl)ethyl)benzamide (21.0 mg, 78%) as an orange powder.

**$^{1}$H NMR (400 MHz, DMSO-$d_6$):** δ 9.35 (d, *J* = 7.4 Hz, 1H), 8.07 (d, *J* = 7.4 Hz, 1H), 7.79 (d, *J* = 7.8 Hz, 1H), 7.72 (d, *J* = 8.2 Hz, 2H), 7.68 (d, *J* = 4.7 Hz, 1H), 7.62 (d, *J* = 8.2 Hz, 2H), 7.38 (d, *J* = 7.8 Hz, 1H), 5.17 (p, *J* = 7.1 Hz, 1H), 3.96 – 3.84 (m, 1H), 2.87 – 2.75 (m, 1H), 2.56 (d, *J* = 4.6 Hz, 3H), 2.41 – 2.26 (m, 2H), 2.13 – 2.00 (m, 2H), 1.50 (d, *J* = 7.0 Hz, 3H).

**$^{19}$F NMR (376 MHz, DMSO-$d_6$):** δ 60.81 (3F).

**LRMS-ESI (*m/z*):** $[M+H]^+$ 489.9; $[M-H]^-$ 488.2.

##### 4-Cyano-2-(isoquinolin-4-yl)-1-((*trans*)-3-(methylcarbamoyl)cyclobutyl)-*N*-((*S*)-1-(4-(trifluoromethyl)phenyl)ethyl)-1*H*-benzo[*d*]imidazole-7-carboxamide:

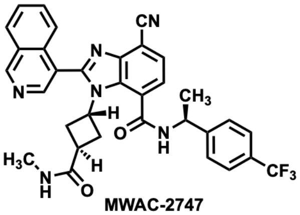


**MWAC-2747**

**Synthesized using General Experimental Procedure for Reduction and Cyclization to form Benzimidazole (B),** white powder (12.0 mg, 39%).

**$^{1}$H NMR (400 MHz, DMSO-$d_6$):** δ 9.56 (s, 1H), 9.40 (s, 1H), 8.78 (s, 1H), 8.33 (d, *J* = 8.1 Hz, 1H), 8.13 (d, *J* = 8.5 Hz, 1H), 8.03 – 7.88 (m, 2H), 7.84 (t, *J* = 8.1 Hz, 1H), 7.73 (d, *J* = 8.1 Hz, 2H), 7.64 (d, *J* = 8.0 Hz, 2H), 7.56 (d, *J* = 7.8 Hz, 1H), 7.52 (d, *J* = 4.8 Hz, 1H), 5.29 – 5.19 (m, 2H), 2.47 (d, *J* = 4.6 Hz, 3H), 2.45 – 2.39 (m, 1H), 2.25 – 1.79 (m, 4H), 1.60 (d, *J* = 7.0 Hz, 3H).

**$^{13}$C NMR (126 MHz, DMSO-$d_6$):** δ 173.7, 165.4, 154.8, 153.1, 148.9, 145.0, 144.4, 132.2, 128.4, 128.3, 127.7, 127.5, 127.4, 126.9, 126.7, 125.6, 125.3, 125.3, 124.1, 123.1, 122.9, 116.7, 103.0, 51.8, 48.9, 32.5, 25.4, 21.7.

**$^{19}$F NMR (376 MHz, DMSO-$d_6$):** δ 60.81 (3F).

**LRMS-ESI (*m/z*):** $[M+H]^+$ 597.0; $[M-H]^-$ 595.2.

#### 7. Structure-activity Relationships for Modifications to the Terminal (Southern) Methyl Amide:

*Note: Synthesis strategy is identical to **Scheme 1**.*

##### 1-((1*r*,3*S*)-3-(Dimethylcarbamoyl)cyclobutyl)-2-(isoquinolin-4-yl)-*N*-((*S*)-1-(4-(trifluoromethyl)phenyl)ethyl)-1*H*-benzo[*d*]imidazole-7-carboxamide:

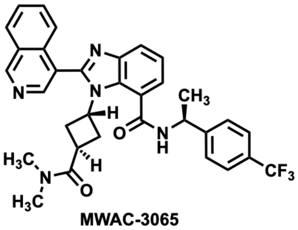


**MWAC-3065**

**Synthesized using General Experimental Procedure for Amide Coupling (C) of MWAC-3063 with *N*,*N*-dimethylamine,** white powder (32.0 mg, 51%).

**$^{1}$H NMR (500 MHz, DMSO-$d_6$):** δ 9.51 (s, 1H), 9.23 (d, *J* = 6.0 Hz, 1H), 8.73 (s, 1H), 8.30 (d, *J* = 8.2 Hz, 1H), 8.13 (d, *J* = 8.4 Hz, 1H), 7.94 – 7.87 (m, 2H), 7.86 – 7.79 (m, 1H), 7.73 (d, *J* = 8.1 Hz, 2H), 7.67 (d, *J* = 8.0 Hz, 2H), 7.49 (dd, *J* = 7.5, 1.2 Hz, 1H), 7.37 (t, *J* = 7.7 Hz, 1H), 5.26 (p, *J* = 7.2 Hz, 1H), 5.08 (p, *J* = 8.2 Hz, 1H), 2.83 – 2.74 (m, 1H), 2.72 (s, 3H), 2.54 (s, 3H), 2.05 (s, 4H), 1.55 (d, *J* = 7.0 Hz, 3H).

**$^{13}C$ NMR (126 MHz, DMSO-$d_6$):** δ 172.3, 166.7, 154.2, 150.5, 149.4, 144.2, 140.7, 132.0, 128.3, 128.2, 126.9, 125.3 (q, $J_{C-F}$ = 3.8 Hz), 124.3, 123.1, 121.8, 121.7, 50.7, 48.6, 36.0, 34.8, 29.9, 22.0.

**$^{19}F$ NMR (376 MHz, DMSO-$d_6$):** δ -62.4.

**HRMS (ESI-TOF) m/z:** $[M+H]^+$ calc′d for $C_{33}H_{31}F_3N_5O_2$ 586.2425. found: 586.2421.

##### *tert*-Butyl 4-((1*S*,3*r*)-3-(2-(isoquinolin-4-yl)-7-(((*S*)-1-(4-(trifluoromethyl)phenyl)ethyl)carbamoyl)-1*H*-benzo[*d*]imidazol-1-yl)cyclobutane-1-carbonyl)piperazine-1-carboxylate:

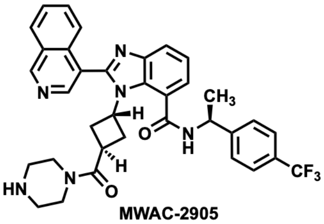


MWAC-2905

**Synthesized using General Experimental Procedure for Amide Coupling (C) of MWAC-3063 with *tert*-butyl piperazine-1-carboxylate followed by deprotection of Boc group *in situ* with dioxane in HCl,** white powder (210 mg, 40%).

**$^{1}H$ NMR (500 MHz, $CDCl_3$):** δ 9.38 (s, 1H), 8.77 (s, 1H), 8.13 – 8.08 (m, 1H), 7.98 (dd, $J$ = 8.1, 1.1 Hz, 1H), 7.78 (t, $J$ = 7.6 Hz, 1H), 7.74 – 7.69 (m, 1H), 7.66 (d, $J$ = 8.1 Hz, 2H), 7.60 (d, $J$ = 8.1 Hz, 2H), 7.46 (d, $J$ = 7.4 Hz, 1H), 7.35 (t, $J$ = 7.8 Hz, 1H), 6.40 (d, $J$ = 7.6 Hz, 1H), 5.48 (p, $J$ = 7.1 Hz, 1H), 5.30 (p, $J$ = 8.2 Hz, 1H), 3.57 (s, 2H), 3.02 (s, 2H), 2.81 (d, $J$ = 5.3 Hz, 2H), 2.65 (d, $J$ = 15.1 Hz, 4H), 2.25 – 2.15 (m, 3H), 2.04 – 1.78 (bs, 3H), 1.72 (d, $J$ = 6.9 Hz, 3H).

**$^{13}C$ NMR (126 MHz, $CDCl_3$):** δ 171.1, 167.4, 154.3, 151.2, 147.1, 144.7, 144.4, 134.2, 132.3, 132.16, 129.8 (q, J = 32.7 Hz), 128.2 (2C), 128.2, 128.1, 126.8 (2C), 125.9 (q, $J_{C-F}$ = 3.7 Hz), 124.5, 124.1 (q, $J_{C-F}$ = 372.1Hz), 123.7, 123.1, 123.0, 122.5, 122.2, 51.0, 49.4, 46.2, 46.1, 45.8, 42.9, 30.5 (2C), 21.8.

**$^{19}F$ NMR (471 MHz, $CDCl_3$):** δ -62.49.

**HRMS:** $C_{35}H_{33}F_3N_6O_2$ calc′d $[M+H]^+$: 627.2690; found: 627.2686.

##### Methyl 2-((1*S*,3*r*)-3-((2-nitro-6-(((*S*)-1-(4-(trifluoromethyl)phenyl)ethyl)carbamoyl)phenyl)amino)cyclobutyl)acetate:

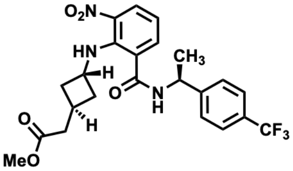


**Synthesized using General Experimental Procedure for SNAr reaction (A),** yellow solid (80.0 mg, 59%)

**$^{1}H$ NMR (500 MHz, $CDCl_3$):** δ 8.13 (dd, $J$ = 8.3, 1.6 Hz, 1H), 7.76 (dd, $J$ = 7.5, 1.7 Hz, 1H), 7.65 (d, $J$ = 8.1 Hz, 2H), 7.51 (d, $J$ = 8.0 Hz, 2H), 7.02 (d, $J$ = 7.7 Hz, 1H), 6.87 (t, $J$ = 7.9 Hz, 1H), 5.34 (p, $J$ = 7.1 Hz, 1H), 3.86 (p, $J$ = 6.9 Hz, 1H), 3.64 (s, 3H), 2.64 –2.58 (m, 1H), 2.32 (dd, $J$ = 7.9, 1.4 Hz, 2H), 2.13 – 1.97 (m, 3H), 1.93 – 1.83 (m, 1H), 1.60 (d, $J$ = 7.0 Hz, 3H).

**$^{13}C$ NMR (126 MHz, $CDCl_3$):** δ 172.6, 166.4, 146.9, 142.6, 138.5, 136.3, 130.1 (q, $J_{C-F}$ = 32.7 Hz) 129.0, 126.7 (2C), 126.6, 126.0 (q, $J_{C-F}$ = 3.7 Hz), 124.1 (q, $J_{C-F}$ = 272.1 Hz), 118.1, 51.6, 51.3, 49.3, 39.7, 36.0, 36.0, 25.6, 21.9.

**$^{19}F$ NMR (471 MHz, $CDCl_3$):** δ -62.56.

**HRMS:** $C_{23}H_{24}F_3N_3O_5$ calc′d $[M+H]^+$: 480.1741; found: 480.1737.178.

**2-((1*S*,3*r*)-3-(2-(Isoquinolin-4-yl)-7-(((*S*)-1-(4-(trifluoromethyl)phenyl)ethyl)carbamoyl)-1*H*-benzo[*d*]imidazol-1-yl)cyclobutyl)acetic acid:**

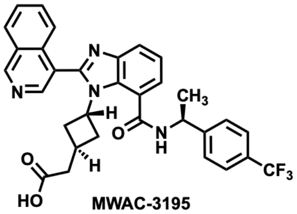


MWAC-3195

**Synthesized using General Experimental Procedure for Reduction and Cyclization to form Benzimidazole (B) with *in situ* hydrolysis of ester,** white powder (60 mg, 10%).

**$^{1}H$ NMR (500 MHz, $CDCl_3$):** δ 9.29 (s, 1H), 8.60 (s, 1H), 8.19 (s, 1H), 8.03 (d, $J$ = 8.2 Hz, 1H), 7.98 (dd, $J$ = 8.1, 1.0 Hz, 1H), 7.78 (t, $J$ = 7.7 Hz, 1H), 7.68 (t, $J$ = 7.6 Hz, 1H), 7.60 (d, $J$ = 8.0 Hz, 2H), 7.51 (s, 2H), 7.45 (d, $J$ = 7.5 Hz, 1H), 7.31 (t, $J$ = 7.7 Hz, 1H), 6.79 (s, 1H), 5.33 (s, 2H), 2.39 – 1.71 (m, 7H), 1.62 (d, $J$ = 7.0 Hz, 3H).

**$^{13}C$ NMR (126 MHz, $CDCl_3$):** δ 175.3, 167.4, 153.6, 150.9, 147.1, 144.8, 143.4, 134.2, 132.5, 132.4, 129.9 (q, $J_{C-F}$ = 31.5 Hz), 128.5, 128.4, 128.2, 126.86 (2C), 125.9 (2C), 124.7, 124.0 (q, $J_{C-F}$ = 272.2 Hz), 123.8, 123.4, 123.0, 122.4, 122.1, 51.6, 49.5, 38.7, 36.0, 35.3, 25.0, 21.9.

**$^{19}F$ NMR (471 MHz, $CDCl_3$):** δ -62.48.

**HRMS:** $C_{32}H_{27}F_3N_4O_3$ calc′d $[M+H]^+$: 573.2108; found: 584.2265.

**1-((1*r*,3*S*)-3-(2-Amino-2-oxoethyl)cyclobutyl)-2-(isoquinolin-4-yl)-*N*-((*S*)-1-(4-(trifluoromethyl)phenyl)ethyl)-1*H*-benzo[*d*]imidazole-7-carboxamide:**

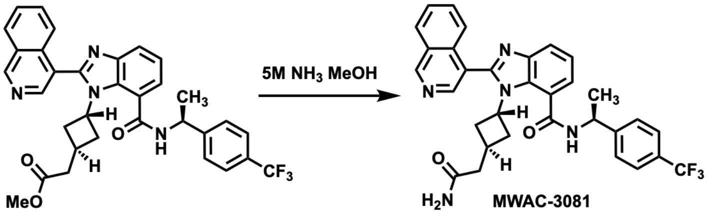


A solution of methyl 2-((1*S*,3*r*)-3-(2-(isoquinolin-4-yl)-7-(((*S*)-1-(4-(trifluoromethyl)phenyl)ethyl)carbamoyl)-1*H*-benzo[*d*]imidazol-1-yl)cyclobutyl)acetate (132 mg, 225 µmol) in 5 mL of 7N ammonia in methanol was heated in sealed tube at $80^{o}C$ for 16h. After cooling the reaction mixture to RT, the solvent was evaporated under *vacuo*, and reaction mixture was diluted with water and extracted with EtOAc (100 mL) and washed brine (3 X 50 mL). The organic layer was concentrated under reduced pressure and purified using flash chromatography with a gradient of 0-10% MeOH in DCM to give desired product as white powder (37.0 mg, 28%).

**$^{1}H$ NMR (500 MHz, $CDCl_3$):** δ 9.34 (s, 1H), 8.69 (s, 1H), 8.14 (s, 1H), 8.07 (d, $J$ = 8.2 Hz, 1H), 8.00 (dd, $J$ = 8.1, 1.1 Hz, 1H), 7.78 (t, $J$ = 7.7 Hz, 1H), 7.73 – 7.68 (m, 1H), 7.66 (d, $J$ = 8.0 Hz, 2H), 7.56 (d, $J$ = 8.0 Hz, 2H), 7.47 (d, $J$ = 7.3 Hz, 1H), 7.34 (t, $J$ = 7.7 Hz, 1H), 6.58 (s, 1H), 5.32 (d, $J$ = 26.6 Hz, 3H), 5.16 (s, 1H), 2.02 (d, $J$ = 138.8 Hz, 7H), 1.68 (d, $J$ = 7.0 Hz, 3H).

**$^{19}F$ NMR (471 MHz, $CDCl_3$):** δ -62.41.

**$^{13}C$ NMR (126 MHz, $CDCl_3$):** δ 173.4, 167.5, 154.2 (2C), 151.4, 147.2, 145.1, 144.5, 134.1, 132.5, 132.1, 129.9 (q, $J_{C-F}$ = 30.2 Hz), 128.3 (2C), 128.16, 126.8 (2C), 125.9 (q, $J_{C-F}$ = 3.6 Hz), 125.2, 124.1(q, $J_{C-F}$ = 372.1 Hz), 123. 7, 123.6, 122.8, 122.2, 122.0, 120.9, 51.5, 49.6, 39.8, 25.2, 22.1.

**HRMS:** $C_{32}H_{28}F_3N_5O_2$ calc′d $[M+H]^+$: 572.2268; found: 572.2266.

##### (*S*)-2-((3-(Methylamino)-3-oxopropyl)amino)-3-nitro-*N*-(1-(4-(trifluoromethyl)phenyl)ethyl)benzamide:

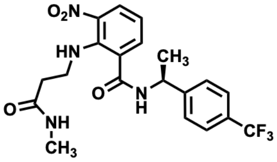


**Synthesized using General Experimental Procedure for SNAr reaction (A),** (111 mg, 90%) as an orange powder.

**$^1H$ NMR (400 MHz, $CDCl_3$):** δ 8.14 (dd, *J* = 8.4, 1.7 Hz, 1H), 7.70 (dd, *J* = 7.5, 1.7 Hz, 1H), 7.66 – 7.60 (m, 3H), 7.52 (d, *J* = 8.1 Hz, 2H), 6.93 (d, *J* = 7.6 Hz, 1H), 6.84 (dd, *J* = 8.4, 7.4 Hz, 1H), 5.42 (s, 1H), 5.39 – 5.28 (m, 1H), 3.48 – 3.14 (m, 2H), 2.76 (d, *J* = 4.8 Hz, 3H), 2.35 – 2.15 (m, 2H), 1.63 (d, *J* = 7.0 Hz, 3H).

**$^{19}F$ NMR (376 MHz, $CDCl_3$):** δ -62.51 (3F).

**LRMS-ESI (*m/z*):** $[M+H]^+$ 439.05.

##### ((*S*)-2-(Isoquinolin-4-yl)-1-(3-(methylamino)-3-oxopropyl)-*N*-(1-(4-(trifluoromethyl)phenyl)ethyl)-1*H*-benzo[*d*]imidazole-7-carboxamide:

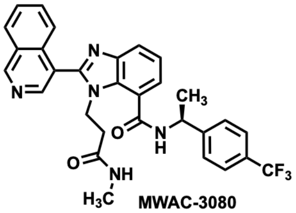


**MWAC-3080**

**Synthesized using General Experimental Procedure for Reduction and Cyclization to form Benzimidazole (B),** white powder (81.0 mg, 59%).

**$^1H$ NMR (400 MHz, DMSO-$d_6$):** δ 9.53 (s, 1H), 9.33 (d, *J* = 7.8 Hz, 1H), 8.68 (s, 1H), 8.33 – 8.26 (m, 1H), 7.90 (dd, *J* = 8.1, 1.1 Hz, 1H), 7.87 – 7.76 (m, 2H), 7.75 – 7.60 (m, 5H), 7.51 (dd, *J* = 7.5, 1.2 Hz, 1H), 7.40 (d, *J* = 7.8 Hz, 1H), 7.38 – 7.32 (m, 1H), 5.26 (pent, *J* = 7.1 Hz, 1H), 4.41 – 4.28 (m, 2H), 2.18 (d, *J* = 4.6 Hz, 3H), 2.14 – 2.08 (m, 2H), 1.51 (d, *J* = 7.0 Hz, 3H).

**$^{13}C$ NMR (126 MHz, DMSO-$d_6$):** δ 169.3, 166.9, 154.7, 151.5, 149.7, 144.8, 144.7, 134.3, 132.3, 131.3, 128.7, 128.5, 128.2, 128.0, 127.7, 127.4, 126.1, 125.7, 125.7, 124.4, 123.5, 123.1, 122.0, 122.0, 122.0, 49.0, 42.7, 35.8, 25.4, 22.3.

**$^{19}F$ NMR (376 MHz, $CDCl_3$):** δ -60.79 (3F).

**LRMS-ESI (*m/z*):** $[M+H]^+$ 546.19; $[M-H^-]^-$ 544.15.

##### (*S*)-4-((2-Nitro-6-((1-(4-(trifluoromethyl)phenyl)ethyl)carbamoyl)phenyl)amino)butanoic acid:

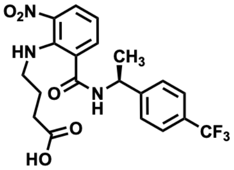


**Synthesized using General Experimental Procedure for SNAr Reaction (A),** yellow solid (435 mg, 70%).

**$^1H$ NMR (500 MHz, DMSO-$d_6$):** δ 12.04 (s, 1H), 9.11 (d, *J* = 7.8 Hz, 1H), 8.00 (dd, *J* = 8.4, 1.7 Hz, 1H), 7.91 (t, *J* = 5.2 Hz, 1H), 7.65 (d, *J* = 8.0 Hz, 2H), 7.60 – 7.48 (m, 3H), 6.77 – 6.65 (m, 1H), 5.08 (p, *J* = 7.1 Hz, 1H), 2.93 – 2.80 (m, 2H), 2.03 (t, *J* = 7.4 Hz, 2H), 1.60 (p, 2H), 1.40 (d, *J* = 7.1 Hz, 3H).

**$^{13}C$ NMR (126 MHz, DMSO-$d_6$):** δ 174.2, 167.6, 149.5, 143.8, 136.4, 135.3, 128.5, 128.1, 127.9, 127.5 (2C), 125.9, 125.8 (q, $J_{C-F}$ = 3.3 Hz), 125.5, 115.6, 49.0, 45.2, 31.2, 25.4, 22.3.

**$^{19}F$ NMR (471 MHz, DMSO-$d_6$):** δ -60.81.

**HRMS (ESI-TOF) m/z:** $[M]^+$ calc'd for $C_{20}H_{21}F_3N_3O_5$ 440.1428. found: 440.1422.

##### (*S*)-4-(2-(Isoquinolin-4-yl)-7-((1-(4-(trifluoromethyl)phenyl)ethyl)carbamoyl)-1*H*-benzo[*d*]imidazol-1-yl)butanoic acid:

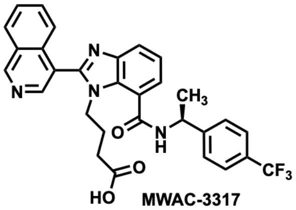


MWAC-3317

**Synthesized using General Experimental Procedure for Reduction and Cyclization to form Benzimidazole (B),** white powder (220 mg, 50%).

**$^1H$ NMR (500 MHz, DMSO-$d_6$):** δ 11.88 (s, 1H), 9.53 (s, 1H), 9.38 (d, $J$ = 7.8 Hz, 1H), 8.71 (s, 1H), 8.30 (d, $J$ = 8.1 Hz, 1H), 7.92 (d, $J$ = 8.0 Hz, 1H), 7.85 (t, $J$ = 7.6 Hz, 1H), 7.79 (t, $J$ = 7.4 Hz, 1H), 7.70 (q, $J$ = 8.2 Hz, 4H), 7.61 (d, $J$ = 8.3 Hz, 1H), 7.52 (d, $J$ = 7.4 Hz, 1H), 7.40 (t, $J$ = 7.7 Hz, 1H), 5.26 (p, $J$ = 7.2 Hz, 1H), 4.09 (t, $J$ = 7.4 Hz, 2H), 1.64 – 1.53 (m, 3H), 1.50 (d, $J$ = 7.0 Hz, 3H), 1.45 – 1.34 (m, 1H).

**$^{13}C$ NMR (126 MHz, DMSO-$d_6$):** δ 173.5, 166.9, 154.9, 151.5, 149.9, 144.8 (2C), 144.7, 134.4, 132.5, 131.3, 128.9, 128.9, 128.6, 128.2, 127.5 (3C), 125.8 (q, $J_{C-F}$ = 4.4 Hz), 124.2, 123.7, 123.1, 122.2, 122.1, 122.0, 49.1, 45.2, 30.3, 25.5, 22.6.

**$^{19}F$ NMR (376 MHz, DMSO-$d_6$):** δ -60.81.

**HRMS (ESI-TOF) m/z:** $[M+H]^+$ calc'd for $C_{30}H_{26}F_3N_4O_3$ 547.1952. found: 547.1940.

##### (*S*)-2-((3-(*N*-Methylsulfamoyl)propyl)amino)-3-nitro-*N*-(1-(4-(trifluoromethyl)phenyl)ethyl)benzamide:

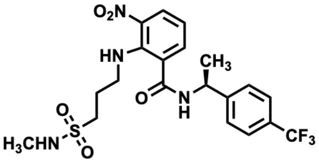


**Synthesized using General Experimental Procedure for SNAr Reaction (A),** yellow solid (285 mg, 69%).

**$^1H$ NMR (500 MHz, DMSO-$d_6$):** δ 9.18 (d, $J$ = 7.6 Hz, 1H), 8.05 (dd, $J$ = 8.4, 1.6 Hz, 1H), 7.98 (t, $J$ = 5.5 Hz, 1H), 7.71 (d, $J$ = 8.1 Hz, 2H), 7.68 – 7.57 (m, 3H), 6.91 (q, $J$ = 4.9 Hz, 1H), 6.79 (t, $J$ = 7.9 Hz, 1H), 5.15 (p, $J$ = 7.2 Hz, 1H), 3.15 – 2.95 (m, 2H), 2.95 – 2.77 (m, 2H), 2.50 (d, $J$ = 4.9 Hz, 4H), 1.91 – 1.68 (m, 2H), 1.47 (d, $J$ = 7.1 Hz, 3H).

**$^{13}C$ NMR (126 MHz, DMSO-$d_6$):** δ 167.6, 149.6, 143.6, 136.2, 135.8, 128.6, 128.4, 128.1, 127.9, 127.6, 125.8 (q, $J_{C-F}$ = 3.9 Hz), 125.3, 124.8 (q, $J_{C-F}$ = 271.9 Hz), 115.8, 49.1, 47.0, 44.3, 28.9, 24.5, 22.4.

**$^{19}F$ NMR (471 MHz, DMSO-$d_6$):** δ -60.80.

**HRMS (ESI-TOF) m/z:** $[M]^+$ calc'd for $C_{20}H_{24}F_3N_4O_5S$ 489.1415. found: 489.1407.

#### (*S*)-2-(Isoquinolin-4-yl)-1-(3-(*N*-methylsulfamoyl)propyl)-*N*-(1-(4-(trifluoromethyl)phenyl)ethyl)-1*H*-benzo[*d*]imidazole-7-carboxamide:

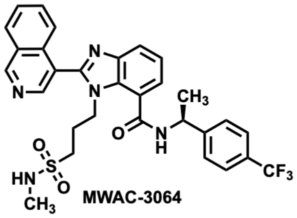


**MWAC-3064**

**Synthesized using General Experimental Procedure for Reduction and Cyclization to form Benzimidazole (B),** white powder (125 mg, 51%).

**$^1H$ NMR (500 MHz, $CDCl_3$):** δ 9.45 – 9.39 (m, 1H), 8.63 (s, 1H), 8.18 – 8.11 (m, 1H), 7.97 (dd, $J$ = 8.1, 1.2 Hz, 1H), 7.80 – 7.71 (m, 2H), 7.68 – 7.62 (m, 3H), 7.59 (d, $J$ = 8.2 Hz, 2H), 7.49 (dd, $J$ = 7.5, 1.1 Hz, 1H), 7.36 (t, $J$ = 7.8 Hz, 1H), 6.88 (d, $J$ = 6.2 Hz, 1H), 5.59 (q, $J$ = 5.1 Hz, 1H), 5.38 (p, $J$ = 7.0 Hz, 1H), 4.47 – 4.34 (m, 1H), 4.27 (m, 1H), 2.66 – 2.59 (m, 1H), 2.57 (d, $J$ = 5.1 Hz, 3H), 2.56 – 2.48 (m, 1H), 2.03 – 1.81 (m, 2H), 1.67 (d, $J$ = 7.0 Hz, 3H).

**$^{13}C$ NMR (126 MHz, $CDCl_3$):** δ 167.6, 154.3, 151.1, 147.0, 144.4, 143.5, 134.9, 132.7, 131.1, 129.9 (q, $J_{C-F}$ = 33.1 Hz), 128.6, 128.6, 128.1, 126.6, 125.9 (q, $J_{C-F}$ = 3.8 Hz), 125.1, 124.1, 123.2, 123.1, 122.5, 122.0, 121.6, 50.0, 47.0, 44.7, 29.0, 24.8, 22.0.

**HRMS (ESI-TOF) m/z:** $[M+H]^+$ calc'd for $C_{30}H_{29}F_3N_5O_3S$ 596.1938. found: 596.1926.

#### 3-Nitro-2-((2-(2-oxopyrrolidin-3-yl)ethyl)amino)-*N*-((*S*)-1-(4-(trifluoromethyl)phenyl)ethyl)benzamide:

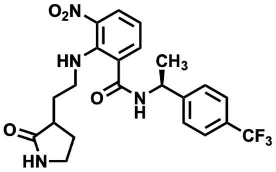


**Synthesized using General Experimental Procedure for SNAr Reaction (A),** yellow solid (405 mg, 77%).

**$^1H$ NMR (500 MHz, DMSO):** δ 9.21 (t, $J$ = 6.9 Hz, 1H), 8.12 – 8.05 (m, 1H), 8.02 (q, $J$ = 4.7 Hz, 1H), 7.73 (d, $J$ = 8.0 Hz, 2H), 7.67 – 7.60 (m, 3H), 7.59 (s, 1H), 6.79 (t, $J$ = 7.9 Hz, 1H), 5.18 (p, $J$ = 7.2 Hz, 1H), 3.22 – 2.78 (m, 4H), 2.13 – 1.74 (m, 3H), 1.52 – 1.46 (m, 3H), 1.45 – 1.27 (m, 2H).

**$^{13}C$ NMR (126 MHz, DMSO):** (1:1 diastereomeric mixture)

Diastereomer 1: δ 177.9, 167.1, 149.2, 143.3, 136.1, 134.8, 128.0, 127.6, 127.4, 127.0, 125.4, 125.3 (q, $J_{C-F}$ = 3.6 Hz), 125.2, 123.3, 115.1, 48.5 (2C), 43.7, 38.3, 31.2, 27.1, 22.0.

Diastereomer 2: δ 177.8, 167.1, 149.1, 143.3, 135.9, 134.6, 128.0, 127.6, 127.4, 127.0, 125.3 (q, $J_{C-F}$ = 3.6 Hz), 125.2, 125.2, 123.3, 115.0, 48.5 (2C), 43.7, 38.3, 31.1, 27.1, 21.9.

**$^{19}F$ NMR (471 MHz, DMSO):** δ -60.79.

**HRMS (ESI-TOF) m/z:** $[M]^+$ calc'd for $C_{22}H_{24}F_3N_4O_4$ 465.1745. found: 465.1742.

#### 2-(Isoquinolin-4-yl)-1-(2-(2-oxopyrrolidin-3-yl)ethyl)-*N*-((*S*)-1-(4-(trifluoromethyl)phenyl)ethyl)-1*H*-benzo[*d*]imidazole-7-carboxamide:

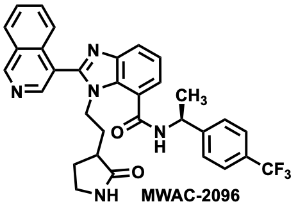


**MWAC-2096**

**Synthesized using General Experimental Procedure for Reduction and Cyclization to form Benzimidazole (B),** white solid (72.0 mg, 58%).

**$^{1}H$ NMR (500 MHz, $CDCl_3$):** δ 9.34 (d, $J$ = 4.0 Hz, 1H), 8.66 (d, $J$ = 11.0 Hz, 1H), 8.09 – 7.86 (m, 2H), 7.74 – 7.61 (m, 2H), 7.58 – 7.47 (m, 3H), 7.47 – 7.26 (m, 2H), 6.63 (dd, $J$ = 23.2, 7.5 Hz, 1H), 5.35 – 5.16 (m, 2H), 4.37 – 4.07 (m, 2H), 2.98 – 2.80 (m, 2H), 2.02 – 1.82 (m, 1H), 1.74 – 1.66 (m, 1H), 1.60 (t, $J$ = 6.4 Hz, 3H), 1.57 – 1.44 (m, 1H), 1.44 – 1.29 (m, 1H), 1.29 – 1.15 (m, 1H), 1.09 – 0.74 (m, 2H).

**$^{13}C$ NMR (126 MHz, $CDCl_3$):** (1:1 diastereomeric mixture)

Diastereomer 1: δ 178.4, 167.2, 154.3, 151.2, 147.5, 144.2, 134.7, 132.6, 132.4, 131.3, 129.7, 129.6, 129.5, 128.4, 128.0, 126.9, 125.8 (q, $J_{C-F}$ = 3.7 Hz), 125.2, 124.3, 123.3, 123.0, 122.9, 122.2, 122.2, 121.7, 49.7, 44.5, 39.8, 37.8, 31.4, 27.0, 22.1.

Diastereomer 2: δ 178.3, 167.1, 154.3, 151.2, 147.4, 144.2, 134.7, 132.6, 132.3, 131.2, 129.7, 129.6, 129.3, 128.4, 128.0, 126.8, 125.7 (q, $J_{C-F}$ = 3.9 Hz), 125.2, 124.3, 123.3, 123.0, 122.9, 122.2, 122.2, 121.7, 49.7, 44.5, 39.8, 37.6, 31.3, 26.8, 22.0.

**$^{19}F$ NMR (471 MHz, $CDCl_3$):** δ -62.42, -62.48.

**HRMS (ESI-TOF) m/z:** $[M]^{+}$ calc′d for $C_{32}H_{29}F_3N_5O_2$ 572.2268. found: 572.2256.

#### (*S*)-1-(3-(Dimethylcarbamoyl)bicyclo[1.1.1]pentan-1-yl)-2-(isoquinolin-4-yl)-*N*-(1-(4-(trifluoromethyl)phenyl)ethyl)-1*H*-benzo[*d*]imidazole-7-carboxamide:

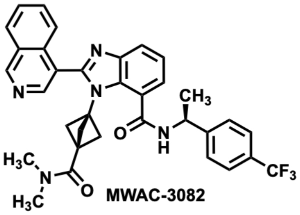


**MWAC-3082**

**Synthesized using General Experimental Procedure for Amide Coupling (C) carboxylic acid intermediate with *N*,*N*-dimethyl amine,** white powder (78.0 mg, 57% ).

**$^{1}H$ NMR (500 MHz, $CDCl_3$):** δ 9.38 (d, $J$ = 2.2 Hz, 1H), 8.70 (d, $J$ = 8.5 Hz, 1H), 8.08 (d, $J$ = 8.1 Hz, 1H), 7.93 (d, $J$ = 7.7 Hz, 1H), 7.84 (dd, $J$ = 13.1, 8.2 Hz, 1H), 7.78 – 7.67 (m, 2H), 7.64 (d, $J$ = 6.8 Hz, 2H), 7.56 (d, $J$ = 8.1 Hz, 2H), 7.43 – 7.38 (m, 1H), 7.37 – 7.29 (m, 1H), 6.82 (q, $J$ = 29.7 Hz, 1H), 5.38 (dt, $J$ = 16.0, 7.8 Hz, 1H), 2.77 (s, 3H), 2.69 (s, 3H), 2.28 – 2.14 (m, 6H), 1.68 (d, $J$ = 7.3 Hz, 3H).

**$^{13}C$ NMR (126 MHz, $CDCl_3$):** δ 168.6, 167.6, 154.6, 153.2, 147.1, 145.2, 144.95, 135.03, 132.8, 131.9, 131.94, 129.91 (q, J = 3.2 Hz), 128.2 (2C), 128.1, 126.7, 126.0 (q, J = 3.2 Hz, 2C), 124.8 (2C), 123.8, 123.5, 123.4, 122.7, 122.6, 56.2, 51.6, 49.6, 49.4, 37.1, 36.8, 36.7, 36.0, 22.5.

**$^{19}F$ NMR (471 MHz, $CDCl_3$):** δ -62.50.

**HRMS:** $C_{34}H_{30}F_3N_5O_2$ calc′d $[M+H]^{+}$: 598.2424; found: 598.2420.

### 8. Correcting the Cellular Efflux Propensity of MWAC-1871:

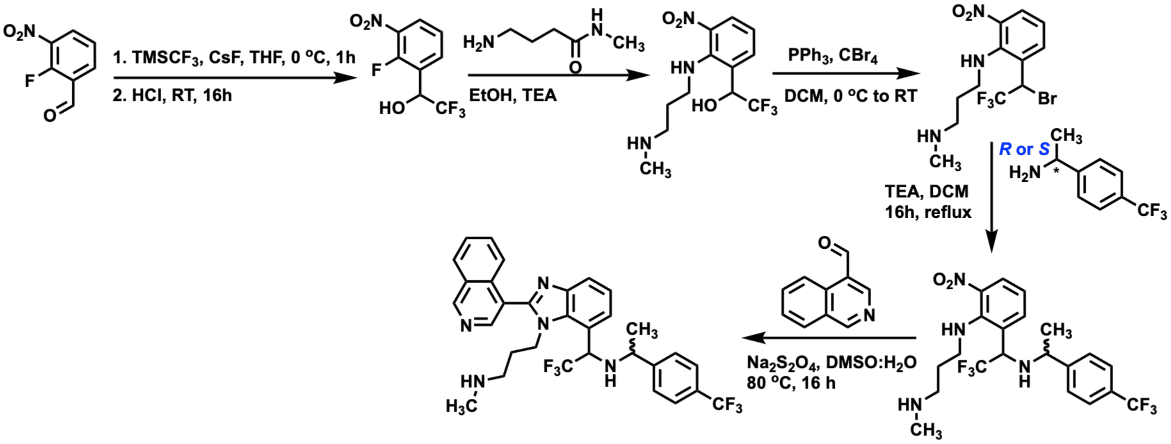


***Scheme 5a. Synthesis of different benzimidazole analogues without an amide***

#### 2,2,2-Trifluoro-1-(2-fluoro-3-nitrophenyl)ethan-1-ol:

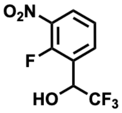


Trifluoromethyltrimethylsilane (0.230 mL, 1.48 mmol) was added to an ice-cold solution of 2-fluoro-3-nitrobenzaldehyde (238 mg, 1.40 mmol) and cesium fluoride (53.1 mg, 0.550 mmol) in anhydrous THF (0.2 M) under a nitrogen atmosphere. The mixture was stirred at 0°C for 1h and the conversion was monitored by TLC. A 4 M solution of HCl in dioxane (1.85 mL, 7.39 mmol) was added and the reaction was warmed to room temperature and stirred for 16h. The reaction was quenched with water and extracted with $Et_2O$ (100 mL). The combined organic phases were washed with water (50 mL) and brine (50 mL). After drying over $Na_2SO_4$ the solvent was evaporated under vacuum. The crude material was purified by column chromatography (Hex:EtOAc) to afforded 2,2,2-trifluoro-1-(2-fluoro-3-nitrophenyl)ethan-1-ol as a yellow oil (822 mg, 86%).

**$^1H$ NMR (400 MHz, $CDCl_3$):** δ 8.19 – 8.09 (m, 1H), 8.01 (t, *J* = 6.8 Hz, 1H), 7.44 (t, *J* = 8.1 Hz, 1H), 5.63 – 5.53 (m, 1H), 2.92 (s, 1H).

**$^{19}F$ NMR (376 MHz, $CDCl_3$):** δ -78.73 (3F), -122.99 (1F).

#### *N*-Methyl-4-((2-nitro-6-(2,2,2-trifluoro-1-hydroxyethyl)phenyl)amino)butanamide:

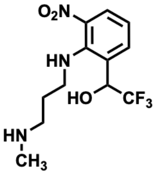


**Synthesized using General Experimental Procedure for SNAr Reaction (A),** yellow solid (230 mg, 82%).

**$^1H$ NMR (400 MHz, $CDCl_3$):** δ 8.03 (dd, *J* = 8.3, 1.5 Hz, 1H), 7.82 (d, *J* = 7.7 Hz, 1H), 7.07 (t, *J* = 8.0 Hz, 1H), 5.97 (s, 1H), 5.58 (s, 1H), 5.53 (q, *J* = 7.3 Hz, 1H), 3.26 – 3.11 (m, 2H), 2.45 – 2.34 (m, 1H), 2.27 – 2.15 (m, 1H), 2.08 – 1.85 (m, 2H).

**$^{19}F$ NMR (376 MHz, $CDCl_3$):** δ -76.21 (3F).

**LRMS-ESI (*m/z*):** $[M+H]^+$ 336.05; $[M-H^-]^-$ 334.15.

#### General Experimental Procedure for Appel Reaction (H).

##### 4-((2-(1-Bromo-2,2,2-trifluoroethyl)-6-nitrophenyl)amino)-*N*-methylbutanamide:

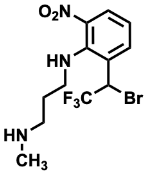


Triphenylphosphine (280 mg, 1.07 mmol) and carbon tetrabromide (354 mg, 1.07 mmol) were added to an ice-cold solution of *N*-methyl-4-((2-nitro-6-(2,2,2-trifluoro-1-hydroxyethyl)phenyl)amino)butanamide (165 mg, 0.535 mmol) in DCM (0.05 M). The mixture was stirred for 15 min at 0°C and then warmed to room temperature and stirred for 16h. The reaction was quenched with water and extracted with DCM (2 X 50 mL). The combined organic phases were washed with water (50 mL) and brine (50 mL). After drying over $Na_2SO_4$ the solvent was evaporated under vacuum. The crude material was purified by column chromatography (DCM : EtOAc) to afforded 4-((2-(1-bromo-2,2,2-trifluoroethyl)-6-nitrophenyl)amino)-*N*-methylbutanamide as yellow solid (143 mg, 67%).

**$^1H$ NMR (400 MHz, $CDCl_3$):** δ 8.03 (dd, *J* = 8.3, 1.5 Hz, 1H), 7.91 (d, *J* = 7.8 Hz, 1H), 7.11 (t, *J* = 8.1 Hz, 1H), 6.02 (s, 1H), 5.78 (q, *J* = 7.4 Hz, 1H), 5.71 (s, 1H), 3.26 – 3.06 (m, 2H), 2.79 (d, *J* = 4.8 Hz, 3H), 2.27 (t, J = 7.2 Hz, 2H), 2.01 – 1.86 (m, 2H).

**$^{19}F$ NMR (376 MHz, $CDCl_3$):** δ -69.06 (3F).

#### General Experimental Procedure for Alkylation (I).

##### *N*-Methyl-4-((2-nitro-6-(2,2,2-trifluoro-1-(((*S*)-1-(4-(trifluoromethyl)phenyl)ethyl)amino)ethyl)phenyl)amino)butanamide:

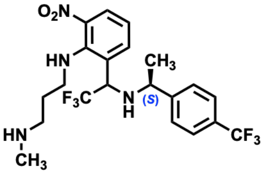


A solution of 4-((2-(1-bromo-2,2,2-trifluoroethyl)-6-nitrophenyl)amino)-*N*-methylbutanamide (150 mg, 0.407 mmol) in DCM (0.05 M) was added to a solution of *S*-1-(4-(trifluoromethyl)phenyl)ethan-1-amine (153 mg, 0.814 mmol) and triethylamine (171 mL, 1.22 mmol) in DCM (0.2 M) via dropping funnel over 15 min. The resulting solution was stirred at room temperature for 16h. The reaction led to the formation of the two diastereomers on a roughly 4:1 ratio. The solvent was evaporated and the residue purified by column chromatography (Hex:EtOAc) followed by reverse-phase chromatography ($H_2O$:$CH_3CN$) to separate the two diastereomers of N-methyl-4-((2-nitro-6-(2,2,2-trifluoro-1-(((S)-1-(4-(trifluoromethyl)phenyl)ethyl)amino)ethyl)phenyl)amino)butanamide.

*Diastereomer 1 (major)*, orange sticky solid (130 mg, 63%).

**$^1H$ NMR (400 MHz, $CDCl_3$):** δ 7.93 (dd, *J* = 8.3, 1.4 Hz, 1H), 7.63 (d, *J* = 8.1 Hz, 2H), 7.47 (d, *J* = 7.0 Hz, 1H), 7.40 (d, *J* = 8.1 Hz, 2H), 6.98 (t, *J* = 7.9 Hz, 1H), 6.28 (s, 1H), 5.24 (s, 1H), 4.34 (s, 1H), 3.61 (q, *J* = 5.9 Hz, 1H), 2.82 – 2.68 (m, 5H), 2.07 – 1.97 (m, 3H), 1.79 – 1.60 (m, 2H), 1.33 (d, *J* = 6.7 Hz, 3H).

**$^{19}F$ NMR (376 MHz, $CDCl_3$)**: δ -62.40 (3F); -72.32 (3F).

**LRMS-ESI (*m/z*):** $[M+H]^+$ 507.10; $[M-H^-]^-$ 505.05.

*Diastereomer 2 (minor)*, orange sticky solid (32.0 mg, 16%).

**$^1H$ NMR (400 MHz, $CDCl_3$):** δ 7.88 (dd, $J$ = 8.3, 1.5 Hz, 1H), 7.56 (d, $J$ = 7.6 Hz, 1H), 7.51 (d, $J$ = 8.1 Hz, 2H), 7.32 (d, $J$ = 8.1 Hz, 2H), 6.96 (t, $J$ = 8.0 Hz, 1H), 5.90 (bs, 1H), 5.37 (s, 1H), 4.65 (q, $J$ = 7.3 Hz, 1H), 3.98 (q, $J$ = 6.5 Hz, 1H), 2.91 – 2.70 (m, 6H), 2.10 – 2.02 (m, 2H), 1.71 (p, $J$ = 7.0 Hz, 2H), 1.41 (d, $J$ = 6.6 Hz, 3H).

**$^{19}F$ NMR (376 MHz, $CDCl_3$):** δ -62.51 (3F); -71.01 (3F).

**LRMS-ESI (*m/z*):** $[M+H]^+$ 507.10; $[M-H^-]^-$ 505.05.

##### 4-(2-(Isoquinolin-4-yl)-7-(2,2,2-trifluoro-1-(((*S*)-1-(4-(trifluoromethyl)phenyl)ethyl)amino)ethyl)-1*H*-benzo[*d*]imidazol-1-yl)-*N*-methylbutanamide:

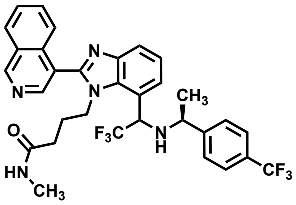


**MWAC-2988-001**

**Synthesized using General Experimental Procedure for Reduction and Cyclization to form Benzimidazole (B) utilizing major diastereomer 1**, white powder (33.0 mg, 50%).

**$^1H$ NMR (400 MHz, DMSO-$d_6$):** δ 9.51 (s, 1H), 8.63 (s, 1H), 8.28 (d, $J$ = 8.0 Hz, 1H), 7.92 (d, $J$ = 7.6 Hz, 1H), 7.88 – 7.82 (m, 3H), 7.78 (t, $J$ = 7.2 Hz, 1H), 7.61 (d, $J$ = 8.4 Hz, 2H), 7.56 (d, $J$ = 8.3 Hz, 2H), 7.47 (t, $J$ = 7.8 Hz, 1H), 7.40 (d, $J$ = 8.3 Hz, 1H), 7.29 (q, $J$ = 4.1 Hz, 1H), 4.78 – 4.67 (m, 1H), 3.97 – 3.89 (m, 1H), 3.87 – 3.78 (m, 1H), 3.68 – 3.53 (m, 1H), 2.24 (d, $J$ = 4.5 Hz, 3H), 1.34 (d, $J$ = 6.5 Hz, 3H), 1.26 (t, $J$ = 6.5 Hz, 2H), 1.21 – 1.13 (m, 1H), 1.00 – 0.84 (m, 1H).

**$^{13}C$ NMR (126 MHz, DMSO-$d_6$):** δ 170.0, 154.4, 151.0, 149.8, 144.2, 144.1, 133.8, 133.4, 132.1, 128.4, 128.4, 128.1, 127.9, 127.6, 127.5, 127.3, 125.5, 125.5, 125.5, 125.5, 123.3, 122.8, 122.8, 122.4, 121.4, 120.5, 118.3, 54.2, 44.6, 30.8, 25.3, 25.1, 25.0.

**$^{19}F$ NMR (376 MHz, DMSO-$d_6$):** δ -60.98 (3F); -71.69 (3F).

**LRMS-ESI (*m/z*):** $[M+H]^+$ 613.90; $[M+HCOO^-]^-$ 658.30.

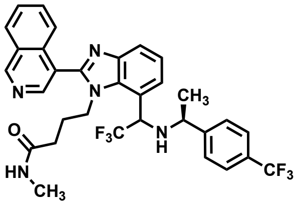


**MWAC-2988-002**

**Synthesized using General Experimental Procedure for Reduction and Cyclization to form Benzimidazole (B) utilizing minor diastereomer 2**, white powder (26.0 mg, 72%).

**$^1H$ NMR (400 MHz, DMSO-$d_6$):** δ 9.52 (s, 1H), 8.63 (s, 1H), 8.33 – 8.26 (m, 1H), 7.93 – 7.76 (m, 3H), 7.76 – 7.66 (m, 2H), 7.50 (s, 4H), 7.47 – 7.42 (m, 1H), 7.40 – 7.33 (m, 2H), 4.86 (m, 1H), 4.27 (app t, $J$ = 6.5 Hz, 1H), 3.77 (t, $J$ = 7.2 Hz, 2H), 2.36 (d, $J$ = 4.6 Hz, 3H), 1.51 (t, $J$ = 6.7 Hz, 2H), 1.39 (d, $J$ = 6.7 Hz, 3H), 1.29 – 1.14 (m, 2H).

**$^{13}C$ NMR (126 MHz, DMSO-$d_6$):** δ 170.4, 154.4, 150.8, 150.5, 150.5, 144.1, 143.8, 133.8, 132.0, 131.8, 128.4, 128.1, 127.6, 127.5, 127.3, 125.5, 124.9, 124.9, 123.5, 123.5, 123.3, 122.8, 122.2, 121.5, 120.1, 120.1, 56.5, 44.6, 30.8, 25.3, 25.1, 24.2.

**$^{19}F$ NMR (376 MHz, DMSO-$d_6$):** δ -60.95 (3F); -70.93 (3F).

**LRMS-ESI (*m/z*):** $[M+H]^+$ 614.25; $[M+HCOO^-]^-$ 658.30.

##### *N*-Methyl-4-((2-nitro-6-(2,2,2-trifluoro-1-(((*R*)-1-(4-(trifluoromethyl)phenyl)ethyl)amino)ethyl)phenyl)amino)butanamide:

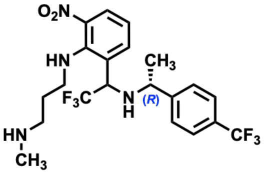


**Synthesized using General Experimental Procedure for Alkylation (I).**

*Diastereomer 1 (major)*, orange sticky solid (144 mg, 67%).

**$^1H$ NMR (400 MHz, $CDCl_3$):** δ 7.91 (dd, *J* = 8.2, 1.3 Hz, 1H), 7.61 (d, *J* = 8.1 Hz, 2H), 7.46 (d, *J* = 7.3 Hz, 1H), 7.40 (d, *J* = 8.0 Hz, 2H), 6.96 (t, *J* = 7.9 Hz, 1H), 6.30 (s, 1H), 5.43 (s, 1H), 4.33 (q, *J* = 7.6 Hz, 1H), 3.61 (q, *J* = 6.6 Hz, 1H), 2.82 – 2.67 (m, 5H), 2.02 – 1.92 (m, 3H), 1.78 – 1.57 (m, 2H), 1.32 (d, *J* = 6.7 Hz, 3H).

**$^{19}F$ NMR (376 MHz, $CDCl_3$):** δ -62.40 (3F); -72.34 (3F).

**LRMS-ESI (*m/z*):** $[M+H]^+$ 507.20; $[M-H^-]^-$ 505.10.

*Diastereomer 2 (minor)*, orange sticky solid (25.0 mg, 49%).

**$^1H$ NMR (400 MHz, $CDCl_3$):** δ 7.87 (dd, *J* = 8.3, 1.5 Hz, 1H), 7.56 (d, *J* = 7.6 Hz, 1H), 7.50 (d, *J* = 8.1 Hz, 2H), 7.32 (d, *J* = 8.1 Hz, 2H), 6.95 (t, *J* = 8.0 Hz, 1H), 5.92 (t, *J* = 5.7 Hz, 1H), 5.43 (s, 1H), 4.65 (q, *J* = 7.3 Hz, 1H), 3.97 (q, *J* = 6.5 Hz, 1H), 2.87 – 2.69 (m, 5H), 2.05 (t, *J* = 7.3 Hz, 3H), 1.71 (p., *J* = 7.0 Hz, 2H), 1.40 (d, *J* = 6.6 Hz, 3H).

**$^{19}F$ NMR (376 MHz, $CDCl_3$):** δ -62.51 (3F); -71.03 (3F).

**LRMS-ESI (*m/z*):** $[M+H]^+$ 507.20; $[M-H^-]^-$ 505.10.

##### 4-(2-(Isoquinolin-4-yl)-7-(2,2,2-trifluoro-1-(((*S*)-1-(4-(trifluoromethyl)phenyl)ethyl)amino)ethyl)-1*H*-benzo[*d*]imidazol-1-yl)-*N*-methylbutanamide:

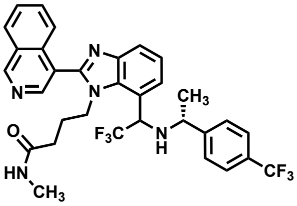


**MWAC-3288-001**

**Synthesized using General Experimental Procedure for Reduction and Cyclization to form Benzimidazole (B) utilizing major diastereomer 1,** white powder (28.0 mg, 51%).

**$^1H$ NMR (400 MHz, DMSO-$d_6$):** δ 9.51 (s, 1H), 8.63 (s, 1H), 8.28 (d, *J* = 7.9 Hz, 1H), 7.92 (d, *J* = 7.6 Hz, 1H), 7.88 – 7.82 (m, 3H), 7.61 (d, *J* = 8.4 Hz, 2H), 7.56 (d, *J* = 8.3 Hz, 2H), 7.47 (t, *J* = 7.8 Hz, 1H), 7.40 (d, *J* = 8.4 Hz, 1H), 7.32 – 7.26 (m, 1H), 4.80 – 4.68 (m, 1H), 3.93 (d, *J* = 10.2 Hz, 1H), 3.85 – 3.78 (m, 1H), 3.69 – 3.55 (m, 1H), 3.36 – 3.24 (m, 1H), 2.24 (d, *J* = 4.6 Hz, 3H), 1.34 (d, *J* = 6.5 Hz, 3H), 1.29 – 1.22 (m, 2H), 1.21 – 1.13 (m, 1H), 1.00 – 0.84 (m, 1H).

**$^{13}C$ NMR (126 MHz, DMSO-$d_6$):** δ 170.0, 154.4, 151.0, 149.8, 144.2, 144.1, 133.8, 133.4, 132.1, 128.4, 128.1, 127.9, 127.6, 127.5, 127.3, 125.5, 125.5, 123.3, 122.8, 122.4, 121.4, 120.5, 118.3, 55.8, 55.6, 54.2, 44.6, 30.8, 25.3, 25.1, 25.0.

**$^{19}F$ NMR (376 MHz, DMSO-$d_6$):** δ -60.98 (3F); -71.70 (3F).

**LRMS-ESI (*m/z*):** $[M+H]^+$ 614.40; $[M+HCOO^-]^-$ 658.20.

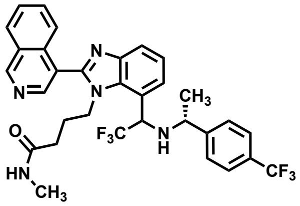


**MWAC-3288-002**

**Synthesized using General Experimental Procedure for Reduction and Cyclization to form Benzimidazole (B) utilizing minor diastereomer 2,** white powder (18.0 mg, 74%).

**$^1H$ NMR (400 MHz, DMSO-$d_6$):** δ 9.52 (s, 1H), 8.63 (s, 1H), 8.29 (d, *J* = 7.8 Hz, 1H), 7.95 – 7.76 (m, 2H), 7.75 – 7.68 (m, 2H), 7.50 (s, 4H), 7.44 (d, *J* = 4.5 Hz, 1H), 7.40 – 7.33 (m, 2H), 4.92 – 4.81 (m, 1H), 4.27 (t, *J* = 6.2 Hz, 1H), 3.77 (t, *J* = 7.2 Hz, 2H), 3.50 (s, 1H), 2.36 (d, *J* = 4.5 Hz, 3H), 1.51 (t, *J* = 6.6 Hz, 2H), 1.39 (d, *J* = 6.7 Hz, 3H), 1.31 – 1.16 (m, 2H).

**$^{13}C$ NMR (126 MHz, DMSO-$d_6$):** δ 170.4, 154.3, 150.8, 150.5, 144.1, 143.8, 133.8, 132.0, 131.8, 128.4, 128.1, 127.8, 127.6, 127.5, 127.3, 127.0, 125.5, 124.9, 124.8, 123.5, 123.3, 122.8, 122.2, 121.5, 120.1, 120.1, 56.5, 44.6, 30.8, 25.3, 25.1, 24.2.

**$^{19}F$ NMR (376 MHz, DMSO-$d_6$):** δ -60.95 (3F); -70.93 (3F).

**LRMS-ESI (*m/z*):** $[M+H]^+$ 614.40; $[M+HCOO^-]^-$ 658.30.

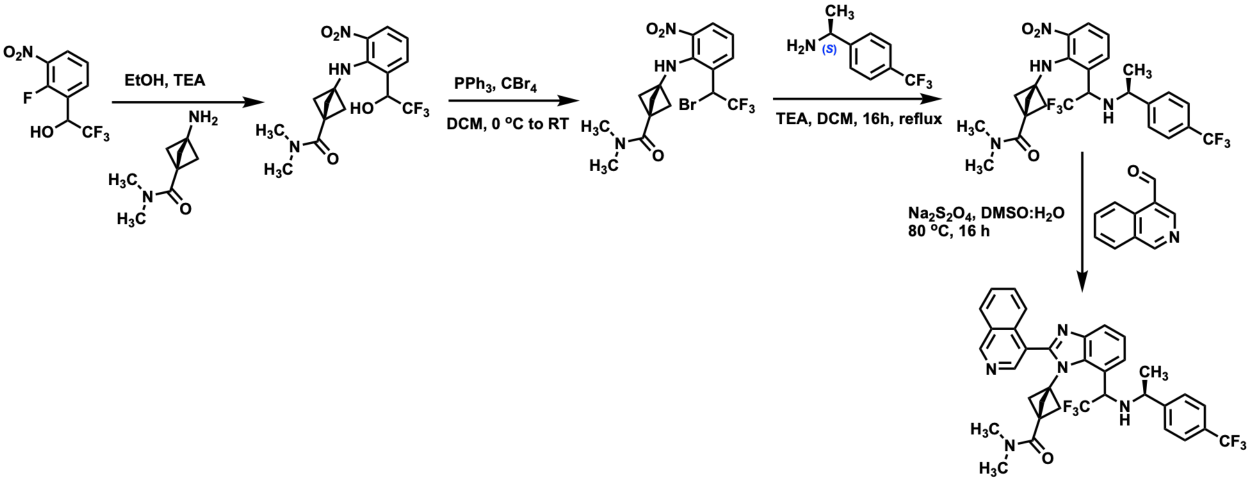


***Scheme 5b. Synthesis of different benzimidazole analogues without amide group and BCP substitution on the south side***

***N*,*N*-Dimethyl-3-((2-nitro-6-(2,2,2-trifluoro-1-hydroxyethyl)phenyl)amino)bicyclo[1.1.1]pentane-1-carboxamide:**

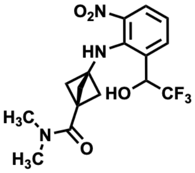


**Synthesized using General Experimental Procedure for SNAr Reaction (A),** Yellow solid (211 mg, 45%).

**$^1H$ NMR (400 MHz, $CDCl_3$):** δ 7.99 (dd, *J* = 8.2, 1.6 Hz, 1H), 7.88 (d, *J* = 7.8 Hz, 1H), 7.32 (t, *J* = 8.0 Hz, 1H), 5.69 (m, 1H), 5.47 (m, 2H), 3.00 (s, 3H), 2.89 (s, 3H), 2.19 – 2.07 (m, 6H).

**$^{19}F$ NMR (376 MHz, $CDCl_3$):** δ -77.89 (3F).

**LRMS-ESI (*m/z*):** $[M+H]^+$ 374.10; $[M-H^-]^-$ 372.05.

**3-((2-(1-Bromo-2,2,2-trifluoroethyl)-6-nitrophenyl)amino)-*N*,*N*-dimethylbicyclo[1.1.1]pentane-1-carboxamide:**

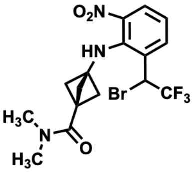


**Synthesized using General Experimental Procedure for Appel Reaction (H),** yellow solid (186 mg, 79%).

**$^1H$ NMR (400 MHz, $CDCl_3$):** δ 8.01 (dd, *J* = 8.2, 1.5 Hz, 2H), 7.38 (t, *J* = 8.1 Hz, 1H), 6.08 (q, *J* = 7.4 Hz, 1H), 5.37 (s, 1H), 2.99 (s, 3H), 2.89 (s, 3H), 2.19 – 2.08 (m, 6H).

**$^{19}F$ NMR (376 MHz, $CDCl_3$):** δ -69.80 (3F).

***N*,*N*-Dimethyl-3-((2-nitro-6-(2,2,2-trifluoro-1-(((*S*)-1-(4-(trifluoromethyl)phenyl)ethyl)amino)ethyl)phenyl)amino)bicyclo[1.1.1]pentane-1-carboxamide:**

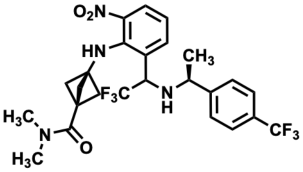


**Synthesized using General Experimental Procedure for Alkylation (I) at 40°C.**

*Diastereomer 1 (major)*, orange sticky solid (144 mg, 62%).

**$^1H$ NMR (400 MHz, $CDCl_3$):** δ 7.91 (dd, *J* = 8.1, 1.3 Hz, 1H), 7.66 – 7.59 (m, 3H), 7.48 (d, *J* = 8.1 Hz, 2H), 7.30 – 7.22 (m, 1H), 5.58 (s, 1H), 4.55 (q, *J* = 7.9 Hz, 1H), 3.75 (q, *J* = 6.6 Hz, 1H), 2.90 (s, 3H), 2.85 (s, 3H), 1.86 (s, 6H), 1.41 (s, 1H), 1.30 (d, *J* = 6.6 Hz, 3H).

**$^{19}F$ NMR (376 MHz, $CDCl_3$):** δ -62.36 (3F); -70.80 (3F).

**LRMS-ESI (*m/z*):** $[M+H]^+$ 545.15; $[M-H^-]^-$ 543.10.

*Diastereomer 2 (minor)*, orange sticky solid (31.0 mg, 13%).

**$^1H$ NMR (400 MHz, $CDCl_3$):** δ 7.85 (dd, *J* = 8.2, 1.5 Hz, 1H), 7.67 (d, *J* = 7.8 Hz, 1H), 7.53 (d, *J* = 8.1 Hz, 2H), 7.37 (d, *J* = 8.1 Hz, 2H), 7.28 – 7.18 (m, 1H), 5.11 (s, 1H), 4.83 (q, *J* = 7.5 Hz, 1H), 4.06 (q, *J* = 6.5 Hz, 1H), 2.31 (s, 1H), 2.91 (s, 3H), 2.86 (s, 3H), 1.88 (s, 6H), 1.40 (d, *J* = 6.5 Hz, 3H).

**$^{19}F$ NMR (376 MHz, $CDCl_3$):** δ -62.51 (3F); -68.64 (3F).

**LRMS-ESI (*m/z*):** $[M+H]^+$ 545.15; $[M-H^-]^-$ 543.10.

**3-(2-(Isoquinolin-4-yl)-7-(2,2,2-trifluoro-1-(((*S*)-1-(4-(trifluoromethyl)phenyl)ethyl)amino)ethyl)-1*H*-benzo[*d*]imidazol-1-yl)-*N*,*N*-dimethylbicyclo[1.1.1]pentane-1-carboxamide:**

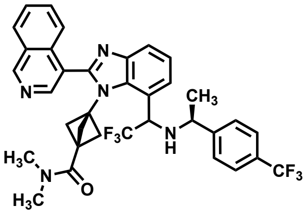


**MWAC-3619-001**

**Synthesized using General Experimental Procedure for Reduction and Cyclization to form Benzimidazole (B) utilizing major diastereomer 1,** white powder (27.0 mg, 45%).

**$^1H$ NMR (400 MHz, DMSO-$d_6$):** *atropisomers observed* δ 9.51 (s, 1H), 8.68 (*atro-1*, s, 0.5H), 8.61 (*atro-2*, s, 0.5H), 8.29 (t, *J* = 8.0 Hz, 1H), 7.97 (dd, *J* = 13.5, 7.2 Hz, 1H), 7.88 – 7.62 (m, 7H), 7.56 – 7.52 (m, 1H), 7.51 (*atro-1*, d, *J* = 1.6 Hz, 0.5H), 7.43 (*atro-2*, d, *J* = 8.2 Hz, 0.5H), 5.04 – 4.74 (m, 1H), 3.98 (*atro-1*, d, *J* = 11.2 Hz, 0.5H), 3.90 (*atro-2*, d, *J* = 11.5 Hz, 0.5H), 3.83 – 3.68 (m, 1H), 2.56 (s, 3H), 2.50 (s, 3H), 1.77 (dd, *J* = 9.4, 1.8 Hz, 1.5H), 1.69 – 1.62 (*atro-1*, m, 1.5H), 1.58 – 1.51 (*atro-2*, m, 1.5H), 1.40 – 1.28 (m, 4.5H).

**$^{13}C$ NMR (126 MHz, DMSO-$d_6$):** *atropisomers observed* δ 165.5, 165.3, 154.3, 154.3, 152.8, 152.6, 150.5, 150.3, 144.5, 135.6, 135.4, 134.5, 134.5, 132.1, 132.0, 127.3, 127.2, 125.8, 124.4, 123.9, 123.7, 123.3, 120.9, 120.8, 119.5, 119.0, 56.0, 55.8, 54.0, 53.9, 50.2, 36.4, 36.3, 35.8, 35.5, 35.2, 35.1, 25.4, 25.4.

**$^{19}F$ NMR (376 MHz, DMSO-$d_6$):** *atropisomers observed* δ -61.02 (3F); -70.29 (*atro-1*, 1.5F); -71.27 (*atro-2*, 1.5F).

**LRMS-ESI (*m/z*):** $[M+H]^+$ 652.80; $[M+HCOO^-]^-$ 696.35.

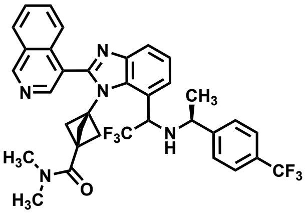


**MWAC-3619-002**

**Synthesized using General Experimental Procedure for Reduction and Cyclization to form Benzimidazole (B) utilizing minor diastereomer 2,** white powder (14.0 mg, 39%).

**$^1H$ NMR (400 MHz, DMSO-$d_6$):** *atropisomers observed* δ 9.52 (s, 1H), 8.64 (*atro-1*, s, 0.5H), 8.62 (*atro-2*, s, 0.5H), 8.29 (t, *J* = 8.8 Hz, 1H), 7.95 (*atro-1*, t, *J* = 7.5 Hz, 0.5H), 7.83 (*atro-2,* t, *J* = 7.3 Hz, 0.5H), 7.80 – 7.70 (m, 3H), 7.66 – 7.55 (m, 2H), 7.55 – 7.46 (m, 3H), 7.47 – 7.37 (m, 1H), 4.96 – 4.84 (m, 1H), 4.27 (q, *J* = 6.6 Hz, 1H), 3.93 – 3.82 (m, 1H), 2.64 (*atro-1*, s, 1.5H), 2.63 (s, 3H), 2.58 (*atro-2*, s, 1.5H), 1.98 – 1.87 (*atro-1*, m, 1.5H), 1.87 – 1.79 (*atro-2*, m, 1.5H), 1.75 – 1.67 (*atro-1*, m, 1.5H), 1.57 – 1.50 (*atro-2*, m, 1.5H), 1.42 – 1.32 (m, 3H).

**$^{13}C$ NMR (126 MHz, DMSO-$d_6$):** *atropisomers observed* δ 165.6, 154.3, 152.6, 150.3, 144.5, 144.2, 144.1, 134.3, 134.1, 133.8, 132.0, 131.9, 128.3, 128.1, 127.5, 127.4, 125.4, 125.3, 125.1, 125.1, 123.7, 123.6, 123.1, 120.4, 120.3, 56.2, 56.0, 50.3, 36.5, 36.4, 36.2, 35.8, 35.2, 24.7, 24.7.

**$^{19}F$ NMR (376 MHz, DMSO-$d_6$):** *atropisomers observed* δ -61.06 (3F); -68.05 (*atro-1*, 1.5F); -69.38 (*atro-2*, 1.5F).

**LRMS-ESI (*m/z*):** $[M+H]^+$ 652.25; $[M+HCOO^-]^-$ 696.25.

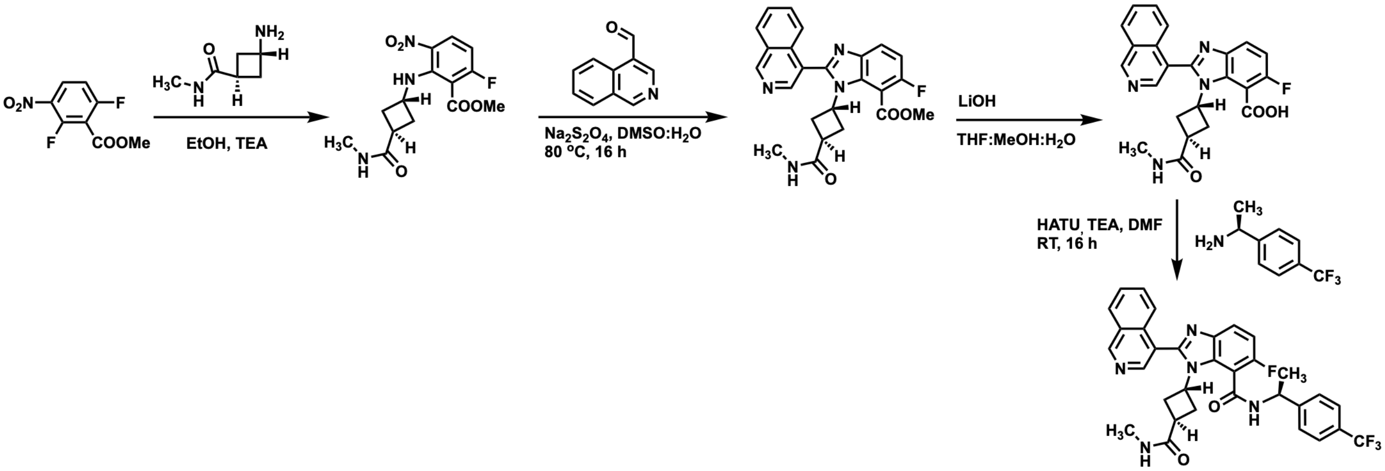


***Scheme 5c. Synthesis of fluorine substituted benzimidazole analogue***

**Methyl 6-fluoro-2-(((1*r*,3*r*)-3-(methylcarbamoyl)cyclobutyl)amino)-3-nitrobenzoate:**

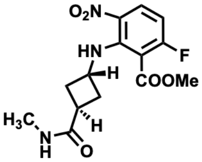


**Synthesized using General Experimental Procedure for SNAr Reaction (A),** yellow solid (121 mg, 81%).

**$^1H$ NMR (400 MHz, $CDCl_3$):** δ 8.72 (s, 1H), 8.26 (dd, *J* = 9.5, 6.0 Hz, 1H), 6.43 (dd, *J* = 9.5, 8.1 Hz, 1H), 5.42 (s, 1H), 4.27 (app p, *J* = 7.9 Hz, 1H), 4.05 (s, 3H), 2.94 – 2.83 (m, 1H), 2.82 (d, *J* = 4.9 Hz, 3H), 2.76 – 2.65 (m, 2H), 2.28 – 2.14 (m, 2H).

**$^{19}F$ NMR (376 MHz, $CDCl_3$):** δ -100.00 (1F).

**LRMS-ESI (*m/z*):** $[M+H]^+$ 326.14.

**Methyl 6-fluoro-2-(isoquinolin-4-yl)-1-((1*r*,3*r*)-3-(methylcarbamoyl)cyclobutyl)-1*H*-benzo[*d*]imidazole-7-carboxylate:**

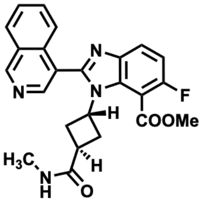


**Synthesized using General Experimental Procedure for Reduction and Cyclization to form Benzimidazole (B),** white powder (102 mg, 85%).

**$^1H$ NMR (400 MHz, Methanol-$d_4$):** δ 9.39 (s, 1H), 8.68 (s, 1H), 8.21 (d, *J* = 8.2 Hz, 1H), 7.94 – 7.81 (m, 3H), 7.76 (dd, *J* = 8.1, 6.7, 1H), 7.19 (dd, *J* = 10.7, 8.9 Hz, 1H), 5.37 – 5.24 (m, 1H), 4.83 (s, 3H), 2.57 (s, 3H), 2.55 – 2.43 (m, 1H), 2.11 (s, 3H), 1.92 (s, 1H).

**$^{19}F$ NMR (376 MHz, $CDCl_3$):** δ -119.52 (1F).

**LRMS-ESI (*m/z*):** $[M+H]^+$ 433.50.

**6-Fluoro-2-(isoquinolin-4-yl)-1-((1*r*,3*r*)-3-(methylcarbamoyl)cyclobutyl)-1*H*-benzo[*d*]imidazole-7-carboxylic acid:**

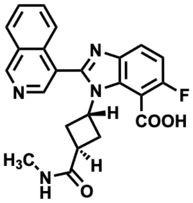


**Synthesized using General Experimental Procedure for Hydrolysis of Methyl Ester to Acid (F),** white powder (91.0 mg, 94%).

**$^1H$ NMR (400 MHz, DMSO-$d_6$):** δ 13.93 (s, 1H), 9.51 (s, 1H), 8.71 (s, 1H), 8.30 (d, *J* = 8.2 Hz, 1H), 8.03 (d, *J* = 8.3 Hz, 1H), 7.98 – 7.88 (m, 2H), 7.82 (t, *J* = 8.1 Hz, 1H), 7.57 (dd, *J* = 4.5, 4.4 Hz, 1H), 7.32 – 7.21 (m, 1H), 5.30 – 5.13 (m, 1H), 3.38 (q, *J* = 7.0 Hz, 1H), 2.47 (d, *J* = 4.6 Hz, 3H), 2.27 – 1.98 (m, 4H).

**$^{19}F$ NMR (376 MHz, DMSO-$d_6$):** δ -119.29 (1F).

**LRMS-ESI (*m/z*):** $[M+H]^+$ 419.10; $[M-H^-]^-$ 417.22.

**6-Fluoro-2-(isoquinolin-4-yl)-1-((1*r*,3*S*)-3-(methylcarbamoyl)cyclobutyl)-*N*-((*S*)-1-(4-(trifluoromethyl)phenyl)ethyl)-1*H*-benzo[*d*]imidazole-7-carboxamide:**

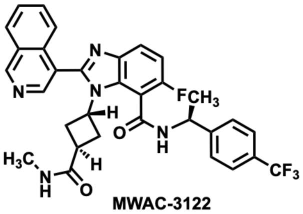


**MWAC-3122**

**Synthesized using General Experimental Procedure for Amide Coupling (C),** white powder (25.0 mg, 59%).

**$^1H$ NMR (400 MHz, DMSO-$d_6$):** δ 9.53 (s, 1H), 9.44 (d, *J* = 7.6 Hz, 1H), 8.72 (s, 1H), 8.31 (d, J = 8.1 Hz, 1H), 7.96 – 7.78 (m, 4H), 7.74 (d, *J* = 8.2 Hz, 2H), 7.65 (d, *J* = 8.1 Hz, 2H), 7.54 (app q, *J* = 4.6 Hz, 1H), 7.25 (dd, *J* = 10.4, 8.8 Hz, 1H), 5.29 (m, 1H), 5.25 – 5.14 (m, 1H), 2.50 – 2.48 (m, 3H), 2.48 – 2.46 (m, 1H), 2.28 – 1.98 (m, 4H), 1.55 (d, *J* = 7.0 Hz, 3H).

**$^{13}C$ NMR (126 MHz, DMSO-$d_6$):** δ 173.7, 161.8, 157.1, 154.7, 154.2, 150.8, 149.1, 144.0, 140.1, 133.5, 132.0, 128.3, 128.2, 127.6, 127.6, 127.3, 126.8, 125.7, 125.2, 124.1, 123.3, 123.0, 121.6, 121.5, 110.8, 110.7, 50.6, 48.8, 40.2, 32.1, 25.5, 21.9.

**$^{19}F$ NMR (376 MHz, DMSO-$d_6$):** δ -60.78 (3F), -120.86 (1F).

**LRMS-ESI (m/z):** $[M+H]^+$ 590.05; $[M-H^-]^-$ 588.30.

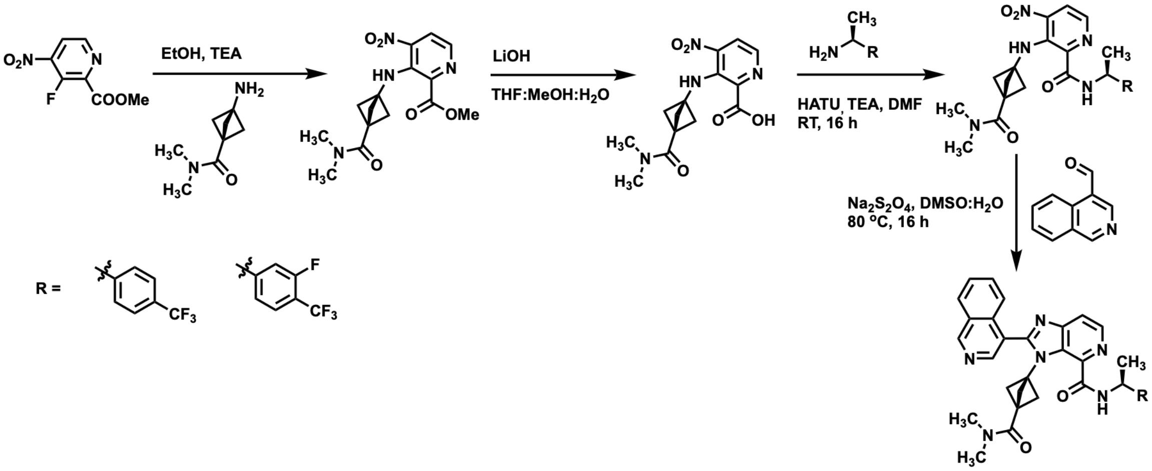


***Scheme 5d. Synthesis of 6-aza-benzimidazole analogues***

##### Methyl 3-((3-(dimethylcarbamoyl)bicyclo[1.1.1]pentan-1-yl)amino)-4-nitropicolinate:

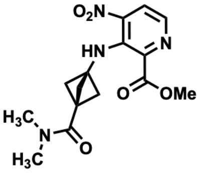


**Synthesized using General Experimental Procedure for SNAr Reaction (A),** yellow sticky solid (33.0 mg, 66%).

**$^1H$ NMR (400 MHz, $CDCl_3$):** δ 8.33 (s, 1H), 8.23 (d, $J$ = 4.9 Hz, 1H), 7.67 (d, $J$ = 5.0 Hz, 1H), 4.00 (s, 3H), 3.01 (s, 3H), 2.90 (s, 3H), 2.32 (s, 6H).

**LRMS-ESI (*m/z*):** $[M+H]^+$ 335.05.

##### 3-((3-(Dimethylcarbamoyl)bicyclo[1.1.1]pentan-1-yl)amino)-4-nitropicolinic acid:

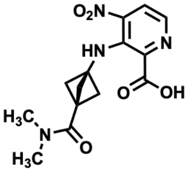


**Synthesized using General Experimental Procedure for Hydrolysis of Methyl Ester to Acid (F)** and crude was carried to next step without purification, yellow solid (102 mg, 97%).

**LRMS-ESI (*m/z*):** $[M+H]^+$ 321.05.

##### (*S*)-3-((3-(Dimethylcarbamoyl)bicyclo[1.1.1]pentan-1-yl)amino)-4-nitro-*N*-(1-(4-(trifluoromethyl)phenyl)ethyl)picolinamide:

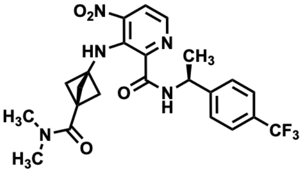


**Synthesized using General Experimental Procedure for Amide Coupling (C),** yellow sticky solid (31.0 mg, 67%).

**$^1H$ NMR (400 MHz, $CDCl_3$):** δ 9.48 (s, 1H), 8.51 (d, $J$ = 7.9 Hz, 1H), 8.00 (d, $J$ = 5.0 Hz, 1H), 7.64 – 7.56 (m, 3H), 7.48 (d, $J$ = 8.3 Hz, 2H), 5.22 (app p, $J$ = 7.1 Hz, 1H), 3.01 (s, 3H), 2.90 (s, 3H), 2.31 (s, 6H), 1.61 (d, $J$ = 7.0 Hz, 3H).

**$^{19}F$ NMR (376 MHz, $CDCl_3$):** δ -62.52 (3F).

**LRMS-ESI (*m/z*):** $[M+H]^+$ 492.15; $[M-H]^-$ 490.05.

**(*S*)-3-(3-(Dimethylcarbamoyl)bicyclo[1.1.1]pentan-1-yl)-2-(isoquinolin-4-yl)-*N*-(1-(4-(trifluoromethyl)phenyl)ethyl)-3*H*-imidazo[4,5-c]pyridine-4-carboxamide:**

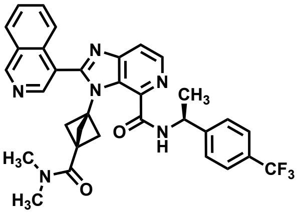


**MWAC-3943**

**Synthesized using General Experimental Procedure for Reduction and Cyclization to form Benzimidazole (B),** white powder (5.0 mg, 20%).

**$^{1}H$ NMR (400 MHz, DMSO-$d_6$):** δ 9.64 (d, *J* = 8.2 Hz, 1H), 9.58 (s, 1H), 8.73 (d, *J* = 1.6 Hz, 1H), 8.53 (d, *J* = 5.4 Hz, 1H), 8.33 (d, *J* = 7.9 Hz, 1H), 7.96 (d, *J* = 5.4 Hz, 1H), 7.89 (t, *J* = 7.4 Hz, 1H), 7.83 (d, *J* = 7.4 Hz, 1H), 7.77 – 7.62 (m, 5H), 5.35 – 5.18 (m, 1H), 2.65 – 2.56 (m, 6H), 2.14 – 2.01 (m, 6H), 1.56 (d, *J* = 7.1 Hz, 3H).

**$^{13}C$ NMR (126 MHz, DMSO-$d_6$):** δ 166.3, 166.1, 154.9, 149.8, 149.1, 144.5, 140.8, 140.5, 140.5, 133.9, 132.2, 128.4, 127.7, 127.3, 127.0, 125.6, 125.3, 125.2, 125.2, 123.9, 122.9, 122.6, 116.2, 69.7, 55.5, 54.9, 51.0, 51.0, 48.3, 36.4, 35.1, 22.3, 22.0.

**$^{19}F$ NMR (376 MHz, DMSO-$d_6$):** δ -60.73 (3F).

**LRMS-ESI (*m/z*):** $[M+H]^+$ 599.20; $[M-H]^-$ 597.20.

**(*S*)-3-((3-(Dimethylcarbamoyl)bicyclo[1.1.1]pentan-1-yl)amino)-*N*-(1-(3-fluoro-4-(trifluoromethyl)phenyl)ethyl)-4-nitropicolinamide:**

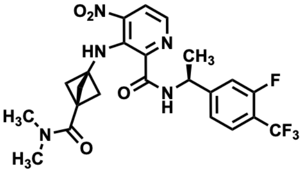


**Synthesized using General Experimental Procedure for Amide Coupling (C),** yellow sticky solid (105 mg, 94%).

**$^{1}H$ NMR (400 MHz, $CDCl_3$):** δ 9.42 (s, 1H), 8.50 (d, *J* = 7.7 Hz, 1H), 8.03 – 7.97 (m, 1H), 7.63 – 7.54 (m, 2H), 7.24 (d, *J* = 8.2 Hz, 1H), 7.19 (d, *J* = 11.3 Hz, 1H), 5.24 – 5.13 (m, 1H), 2.90 (s, 3H), 2.87 (s, 3H), 2.31 (s, 6H), 1.60 (d, *J* = 7.0 Hz, 3H).

**$^{19}F$ NMR (376 MHz, $CDCl_3$):** δ -61.26 (3F); -113.55 (1F).

**LRMS-ESI (*m/z*):** $[M+H]^+$ 510.00; $[M-H]^-$ 508.10.

**(*S*)-3-(3-(Dimethylcarbamoyl)bicyclo[1.1.1]pentan-1-yl)-*N*-(1-(3-fluoro-4-(trifluoromethyl)phenyl)ethyl)-2-(isoquinolin-4-yl)-3*H*-imidazo[4,5-c]pyridine-4-carboxamide:**

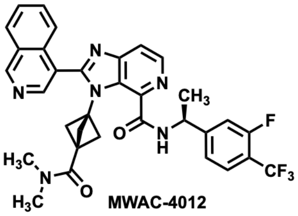


**MWAC-4012**

**Synthesized using General Experimental Procedure for Reduction and Cyclization to form Benzimidazole (B),** white powder (14.0 mg, 23%).

**$^{1}H$ NMR (400 MHz, DMSO-$d_6$):** δ 9.67 (d, *J* = 8.1 Hz, 1H), 9.58 (s, 1H), 8.73 (s, 1H), 8.54 (d, *J* = 5.4 Hz, 1H), 8.33 (d, *J* = 8.0 Hz, 1H), 7.97 (d, *J* = 5.4 Hz, 1H), 7.89 (t, *J* = 7.5 Hz, 1H), 7.84 (d, *J* = 7.4 Hz, 1H), 7.81 – 7.74 (m, 1H), 7.67 (t, *J* = 12.4 Hz, 2H), 7.56 (d, *J* = 7.9 Hz, 1H), 5.37 – 5.25 (m, 1H), 2.61 (s, 6H), 2.16 – 1.99 (m, 6H), 1.55 (d, *J* = 7.0 Hz, 3H).

**$^{13}C$ NMR (126 MHz, DMSO-$d_6$):** δ 166.4, 166.1, 157.6, 155.3, 154.9, 152.8, 149.8, 144.6, 140.8, 140.3, 133.9, 132.2, 130.1, 128.4, 127.4, 124.0, 122.7, 122.7, 122.5, 121.3, 116.3, 114.8, 114.6, 59.7, 55.4, 51.0, 51.0, 48.0, 36.4, 35.2, 22.1, 20.7, 14.0.

**$^{19}F$ NMR (376 MHz, DMSO-$d_6$):** δ -59.73 (3F); -115.88 (1F).

**LRMS-ESI (*m/z*):** $[M+H]^+$ 617.30.

#### 9. Eastern Aromatic Ring Functionalization Improves Potency:

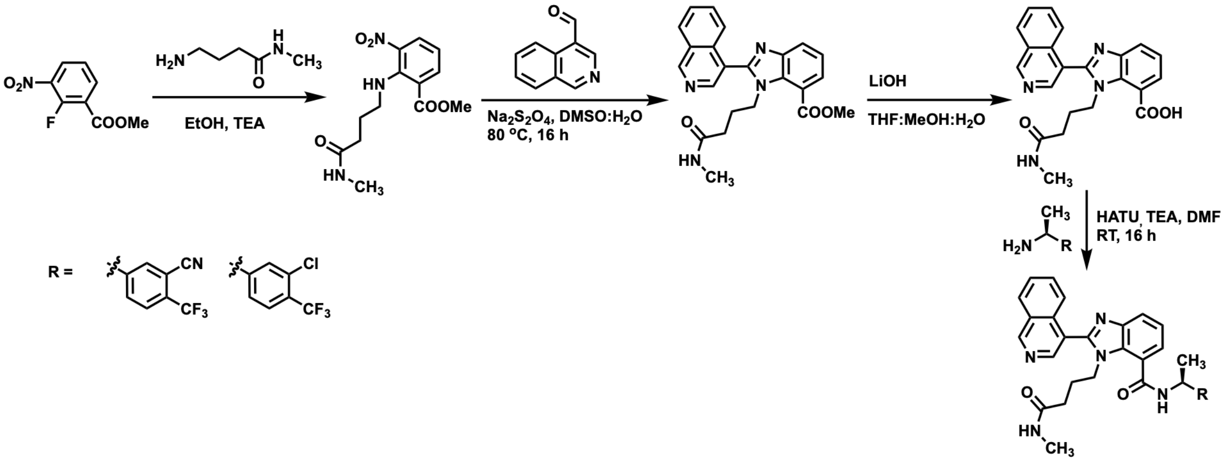


***Scheme 6. Synthesis of benzimidazole analogues with functionalized eastern aromatic rings***

##### Methyl 2-((4-(methylamino)-4-oxobutyl)amino)-3-nitrobenzoate:

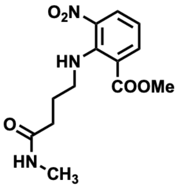


**Synthesized using General Experimental Procedure for SNAr Reaction (A), y**ellow solid (305 mg, 83%).

**$^1H$ NMR (400 MHz, $CDCl_3$):** δ 8.40 (s, 1H), 8.05 (dd, *J* = 7.7, 1.7 Hz, 1H), 7.94 (d, *J* = 8.2 Hz, 1H), 6.67 (t, *J* = 8.0 Hz, 1H), 5.52 (s, 1H), 3.90 (s, 3H), 2.97 (td, *J* = 6.9, 4.8 Hz, 2H), 2.78 (d, *J* = 4.9 Hz, 3H), 2.23 (t, *J* = 7.4 Hz, 2H), 2.06 – 1.93 (m, 2H).

**LRMS-ESI (*m/z*):** $[M+H]^+$ 295.8; $[M-H]^-$ 294.2.

##### Methyl 2-(isoquinolin-4-yl)-1-(4-(methylamino)-4-oxobutyl)-1*H*-benzo[*d*]imidazole-7-carboxylate:

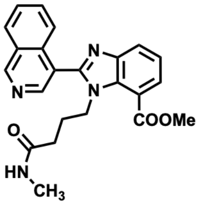


**Synthesized using General Experimental Procedure for Reduction and Cyclization to form Benzimidazole (B),** white powder (538 mg, 79%).

**$^1H$ NMR (400 MHz, DMSO-$d_6$):** δ 9.55 (s, 1H), 8.76 (s, 1H), 8.32 (dd, *J* = 8.0, 1.2 Hz, 1H), 8.05 (dd, *J* = 8.0, 1.2 Hz, 1H), 7.91 – 7.80 (m, 3H), 7.71 – 7.65 (m, 1H), 7.49 – 7.39 (m, 2H), 4.26 (t, *J* = 7.1 Hz, 2H), 3.96 (s, 3H), 2.31 (d, *J* = 4.5 Hz, 3H), 1.67 – 1.59 (m, 2H), 1.58 – 1.49 (m, 2H).

**LRMS-ESI (*m/z*):** $[M+H]^+$ 402.8.

#### 2-(Isoquinolin-4-yl)-1-(4-(methylamino)-4-oxobutyl)-1*H*-benzo[*d*]imidazole-7-carboxylic acid:

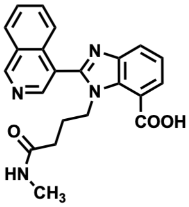


**Synthesized using General Experimental Procedure for Hydrolysis of Methyl Ester to Acid (F),** white powder (285 mg, 98%).

**$^1H$ NMR (400 MHz, DMSO-$d_6$)**: δ 9.51 (s, 1H), 8.68 (s, 1H), 8.29 (d, *J* = 7.9 Hz, 1H), 7.88 – 7.74 (m, 2H), 7.66 (d, *J* = 8.1 Hz, 2H), 7.59 (d, *J* = 7.8 Hz, 1H), 7.37 (d, *J* = 7.2 Hz, 1H), 7.17 (t, *J* = 7.7 Hz, 1H), 4.47 – 4.41 (m, 2H), 2.26 (d, *J* = 4.5 Hz, 3H), 1.70 – 1.60 (m, 4H).

**LRMS-ESI (*m/z*):** $[M+H]^+$ 389.1; $[M-H]^-$ 387.1.

#### (*S*)-*N*-(1-(3-Chloro-4-(trifluoromethyl)phenyl)ethyl)-2-(isoquinolin-4-yl)-1-(4-(methylamino)-4-oxobutyl)-1*H*-benzo[*d*]imidazole-7-carboxamide:

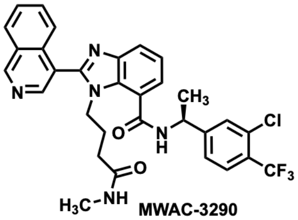


**MWAC-3290**

**Synthesized using General Experimental Procedure for Amide Coupling (C),** white powder (41.0 mg, 67%).

**$^1H$ NMR (400 MHz, DMSO-$d_6$):** δ 9.53 (s, 1H), 9.37 (d, *J* = 7.7 Hz, 1H), 8.72 (s, 1H), 8.34 – 8.27 (m, 1H), 7.93 (dd, *J* = 8.1, 1.1 Hz, 1H), 7.89 – 7.75 (m, 4H), 7.63 (dd, *J* = 8.4, 5.6 Hz, 2H), 7.53 (dd, *J* = 7.5, 1.2 Hz, 1H), 7.46 – 7.34 (m, 2H), 5.26 (app p, *J* = 7.1 Hz, 1H), 4.09 (t, *J* = 6.4 Hz, 2H), 2.27 (d, *J* = 4.6 Hz, 3H), 1.51 (d, *J* = 7.0 Hz, 3H), 1.47 – 1.31 (m, 4H).

**$^{13}C$ NMR (126 MHz, DMSO-$d_6$):** δ 171.0, 166.9, 154.8, 152.0, 151.7, 144.9, 144.7, 134.3, 132.5, 131.2, 131.2, 129.7, 128.8, 128.6, 128.1, 125.9, 125.6, 125.3, 124.7, 124.2, 123.6, 122.9, 122.2, 122.1, 121.9, 48.8, 45.5, 31.6, 26.0, 25.5, 22.3.

**$^{19}F$ NMR (376 MHz, DMSO-$d_6$):** δ -60.93 (3F).

**LRMS-ESI (*m/z*):** $[M+H]^+$ 594.25; $[M-H]^-$ 592.20.

#### (*S*)-*N*-(1-(3-Cyano-4-(trifluoromethyl)phenyl)ethylidene)-2-methylpropane-2-sulfinamide:

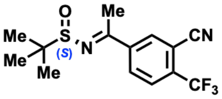


**Synthesized using General Experimental Procedure for Ellman Imine Formation,** yellow oil (96.0 mg, 52%).

**$^1H$ NMR (400 MHz, $CDCl_3$):** δ 8.29 (s, 1H), 8.15 (d, *J* = 8.2 Hz, 1H), 7.87 (d, *J* = 8.3 Hz, 1H), 2.82 (s, 3H), 1.34 (s, 9H).

**$^{19}F$ NMR (376 MHz, $CDCl_3$):** δ -62.07.

**LRMS-ESI (*m/z*):** $[M+H]^+$ 317.20.

##### (*S*)-*N*-((*S*)-1-(3-Cyano-4-(trifluoromethyl)phenyl)ethyl)-2-methylpropane-2-sulfinamide:

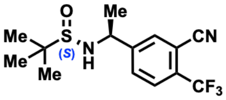


**Synthesized using General Experimental Procedure for Stereoselective Imine Reduction,** white powder (91.0 mg, 90%, *ee* = 84% determined by SFC).

**$^{1}H$ NMR (400 MHz, $CDCl_3$):** δ 7.83 (s, 1H), 7.80 – 7.69 (m, 2H), 4.69 – 4.51 (m, 1H), 3.57 (d, $J$ = 4.6 Hz, 1H), 1.55 (d, $J$ = 6.7 Hz, 3H), 1.24 (s, 9H).

**$^{19}F$ NMR (376 MHz, $CDCl_3$):** δ -61.80 (3F).

**LRMS-ESI (*m/z*):** $[M+H]^+$ 319.15.

##### (*S*)-5-(1-Aminoethyl)-2-(trifluoromethyl)benzonitrile hydrochloride:

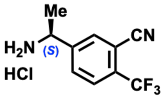


**Synthesized using General Experimental Procedure for Sulfinamide Deprotection,** yellow solid (68.0 mg, 95%).

**$^{1}H$ NMR (400 MHz, Methanol-$d_4$):** δ 8.13 (s, 1H), 8.07 – 7.95 (m, 2H), 4.67 (q, $J$ = 7.0 Hz, 1H), 1.68 (d, $J$ = 6.7 Hz, 3H).

**$^{19}F$ NMR (376 MHz, Methanol-$d_4$):** δ -63.48 (3F).

**LRMS-ESI (*m/z*):** $[M+H]^+$ 215.15.

##### (*S*)-*N*-(1-(3-Cyano-4-(trifluoromethyl)phenyl)ethyl)-2-(isoquinolin-4-yl)-1-(4-(methylamino)-4-oxobutyl)-1*H*-benzo[*d*]imidazole-7-carboxamide:

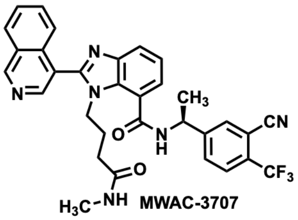


**Synthesized using General Experimental Procedure for Amide Coupling (C),** white powder (10.0 mg, 22%, *ee* = 84% determined by SFC).

**$^{1}H$ NMR (400 MHz, DMSO-$d_6$):** δ 8.70 (s, 1H), 8.57 (d, $J$ = 7.6 Hz, 1H), 7.88 (s, 1H), 7.47 (d, $J$ = 7.6 Hz, 1H), 7.42 (s, 1H), 7.24 – 7.14 (m, 2H), 7.10 (dd, $J$ = 8.1, 1.0 Hz, 1H), 7.05 – 6.92 (m, 2H), 6.78 (d, $J$ = 8.3 Hz, 1H), 6.73 (dd, $J$ = 7.4, 1.0 Hz, 1H), 6.62 – 6.51 (m, 2H), 4.54 – 4.42 (m, 1H), 3.31 – 3.18 (m, 2H), 1.44 (d, $J$ = 4.6 Hz, 3H), 0.69 (d, $J$ = 7.1 Hz, 3H), 0.65 – 0.62 (m, 3H), 0.59 – 0.52 (m, 1H).

**$^{13}C$ NMR (126 MHz, DMSO-$d_6$):** δ 171.0, 167.0, 154.8, 151.7, 151.0, 151.0, 144.9, 144.7, 134.3, 133.7, 132.5, 132.0, 129.4, 128.8, 128.6, 128.1, 127.9, 124.2, 123.7, 122.8, 122.3, 122.1, 121.9, 116.0, 109.1, 109.1, 48.8, 45.5, 31.6, 25.9, 25.5, 22.2.

**$^{19}F$ NMR (376 MHz, DMSO-$d_6$):** δ -60.44 (3F).

**LRMS-ESI (*m/z*):** $[M+H]^+$ 585.15; $[M-H]^-$ 583.20

### 10. Combining Favorable Structural Modification from Prior SAR Efforts: Additional South Side Modifications and Tuning of Polarity:

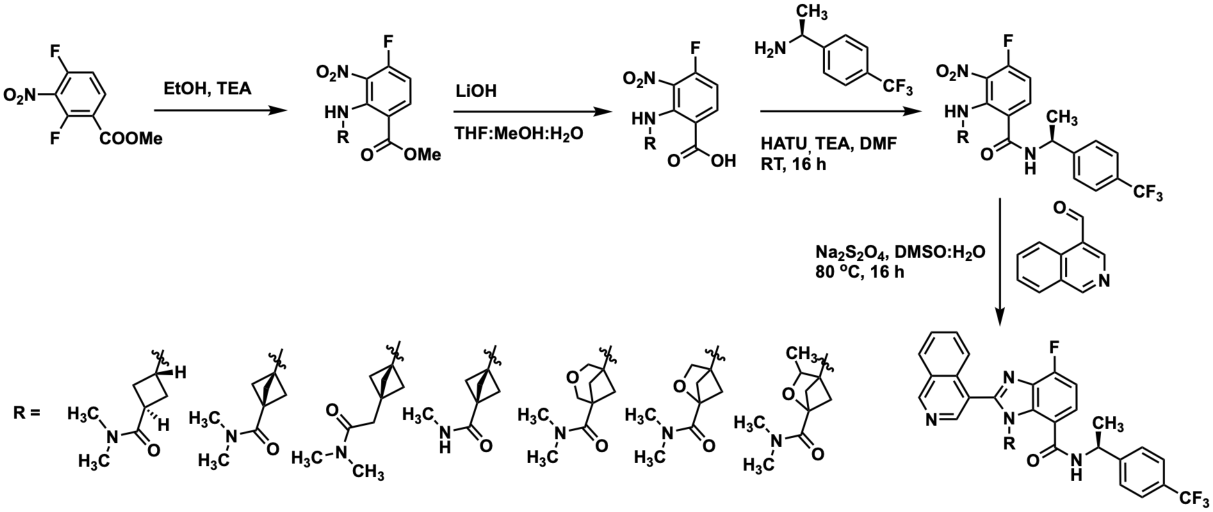


***Scheme 7a. Synthesis of benzimidazole N1-modifications (south side) with fluorine in the back pocket***

#### Methyl 2-(((1*r*,3*r*)-3-(dimethylcarbamoyl)cyclobutyl)amino)-4-fluoro-3-nitrobenzoate:

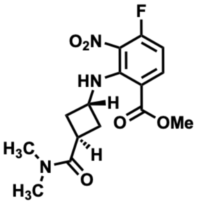


**Synthesized using General Experimental Procedure for SNAr reaction (A),** yellow solid (113 mg, 48%)

**$^1H$ NMR (400 MHz, $CDCl_3$):** δ 8.84 (d, *J* = 6.5 Hz, 1H), 8.08 – 7.99 (m, 1H), 6.46 – 6.36 (m, 1H), 3.93 – 3.72 (m, 4H), 3.34 – 3.22 (m, 1H), 2.93 (s, 3H), 2.86 (s, 3H), 2.79 – 2.66 (m, 2H), 2.24 – 2.10 (m, 2H).

**$^{19}F$ NMR (376 MHz, $CDCl_3$):** δ -113.16 (1F).

**LRMS-ESI (*m/z*):** $[M+H]^+$ 340.05.

#### 2-(((1*r*,3*r*)-3-(Dimethylcarbamoyl)cyclobutyl)amino)-4-fluoro-3-nitrobenzoic acid:

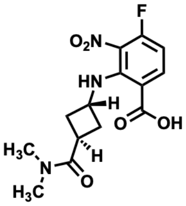


**Synthesized using General Experimental Procedure for Hydrolysis of Methyl Ester to Acid (F),** yellow solid (105 mg, 97%). *Note: no NMR was taken, material carried directly to the next step.*

**LRMS-ESI (*m/z*):** $[M+H]^+$ 322.15; $[M-H]^-$ 324.10.

**2-(((1*r*,3*S*)-3-(Dimethylcarbamoyl)cyclobutyl)amino)-4-fluoro-3-nitro-*N*-((*S*)-1-(4-(trifluoromethyl)phenyl)ethyl)benzamide:**

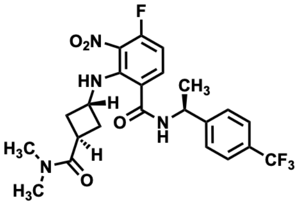


**Synthesized using General Experimental Procedure for Amide Coupling (C),** orange solid (82.0 mg, 51%).

**$^{1}H$ NMR (400 MHz, $CDCl_3$):** δ 7.79 (d, *J* = 7.6 Hz, 1H), 7.65 – 7.56 (m, 3H), 7.49 (d, *J* = 8.1 Hz, 2H), 7.02 (d, *J* = 7.2 Hz, 1H), 6.51 (t, *J* = 8.9 Hz, 1H), 5.28 (p, *J* = 7.0 Hz, 1H), 3.85 – 3.72 (m, 1H), 3.22 – 3.10 (m, 1H), 2.90 (s, 3H), 2.83 (s, 3H), 2.64 – 2.51 (m, 2H), 2.13 – 2.04 (m, 2H), 1.60 (d, *J* = 7.0 Hz, 3H).

**$^{19}F$ NMR (376 MHz, $CDCl_3$):** δ -62.51 (3F), -115.82 (1F).

**LRMS-ESI (*m/z*):** $[M+H]^+$ 497.20; $[M-H]^-$ 495.10.

**1-((1*r*,3*S*)-3-(Dimethylcarbamoyl)cyclobutyl)-4-fluoro-2-(isoquinolin-4-yl)-*N*-((*S*)-1-(4-(trifluoromethyl)phenyl)ethyl)-1*H*-benzo[*d*]imidazole-7-carboxamide:**

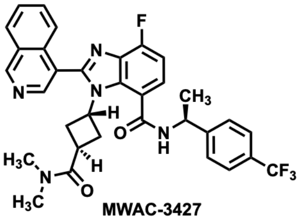


**MWAC-3427**

**Synthesized using General Experimental Procedure for Reduction and Cyclization to form Benzimidazole (B),** white powder (61.0 mg, 61%)

**$^{1}H$ NMR (400 MHz, DMSO-$d_6$):** δ 9.53 (s, 1H), 9.24 (d, *J* = 7.8 Hz, 1H), 8.75 (s, 1H), 8.31 (d, *J* = 8.1 Hz, 1H), 8.15 – 8.08 (m, 1H), 7.93 (t, *J* = 8.4 Hz, 1H), 7.83 (t, *J* = 8.1 Hz, 1H), 7.73 (d, *J* = 8.2 Hz, 2H), 7.66 (d, *J* = 8.2 Hz, 2H), 7.50 (dd, *J* = 8.3, 4.9 Hz, 1H), 7.23 (dd, *J* = 10.1, 8.3 Hz, 1H), 5.25 (app p, *J* = 7.2 Hz, 1H), 5.09 (m, *J* = 8.2 Hz, 1H), 2.79 (t, *J* = 5.8 Hz, 1H), 2.71 (s, 3H), 2.53 (s, 3H), 2.20 – 1.76 (m, 4H), 1.54 (d, *J* = 7.0 Hz, 3H).

**$^{13}C$ NMR (126 MHz, DMSO-$d_6$):** δ 172.6, 166.3, 156.0, 154.9, 153.5, 151.5, 149.7, 144.8, 135.3, 133.5, 133.0, 132.8, 132.6, 128.8, 128.7, 128.1, 127.8, 127.4, 126.1, 125.8, 125.8, 125.7, 124.5, 123.4, 120.3, 107.7, 107.5, 51.5, 49.1, 36.4, 35.2, 30.3, 22.5.

**$^{19}F$ NMR (376 MHz, DMSO-$d_6$):** δ -60.78 (3F), -125.43 (1F).

**LRMS-ESI (*m/z*):** $[M+H]^+$ 604.40; $[M-H]^-$ 602.20.

**Methyl 2-((3-(dimethylcarbamoyl)bicyclo[1.1.1]pentan-1-yl)amino)-4-fluoro-3-nitrobenzoate:**

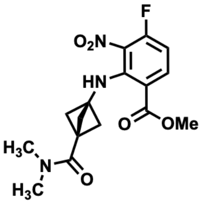


**Synthesized using General Experimental Procedure for SNAr Reaction (A),** yellow solid (834 mg, 52%)

**$^{1}H$ NMR (400 MHz, $CDCl_3$):** δ 8.52 (s, 1H), 8.09 (dd, *J* = 9.0, 6.2 Hz, 1H), 6.64 (t, *J* = 9.0 Hz, 1H), 3.90 (s, 3H), 3.03 (s, 3H), 2.92 (s, 3H), 2.34 (s, 6H).

**$^{19}F$ NMR (376 MHz, $CDCl_3$):** δ -112.18 (1F).

**LRMS-ESI (*m/z*):** $[M+H]^+$ 352.10.

#### 2-((3-(Dimethylcarbamoyl)bicyclo[1.1.1]pentan-1-yl)amino)-4-fluoro-3-nitrobenzoic acid:

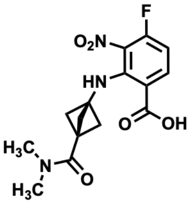


**Synthesized using General Experimental Procedure for Hydrolysis of Methyl Ester to Acid (F),** yellow solid (654 mg, 99%).

**$^1H$ NMR (400 MHz, Methanol-$d_4$):** δ 8.20 (dd, *J* = 9.0, 6.4 Hz, 1H), 6.82 (t, *J* = 9.2 Hz, 1H), 3.09 (s, 3H), 2.91 (s, 3H), 2.31 (s, 6H).

**$^{19}F$ NMR (376 MHz, Methanol-$d_4$):** δ -116.71 (1F).

**LRMS-ESI (*m/z*):** $[M+H]^+$ 338.15; $[M-H]^-$ 336.10.

#### (*S*)-3-((3-Fluoro-2-nitro-6-((1-(4-(trifluoromethyl)phenyl)ethyl)carbamoyl)phenyl)amino)-*N*,*N*-dimethylbicyclo[1.1.1]pentane-1-carboxamide:

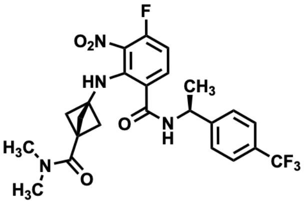


**Synthesized using General Experimental Procedure for Amide Coupling (C),** orange solid (422 mg, 70%)

**$^1H$ NMR (400 MHz, $CDCl_3$):** δ 8.66 (d, *J* = 7.0 Hz, 1H), 8.17 (dd, *J* = 9.0, 6.0 Hz, 1H), 7.62 (d, *J* = 8.1 Hz, 2H), 7.48 (d, *J* = 8.1 Hz, 2H), 7.08 (t, *J* = 9.0 Hz, 1H), 5.35 – 5.23 (m, 1H), 2.90 (s, 3H), 2.88 (s, 3H), 2.03 (s, 6H), 1.60 (d, *J* = 6.6 Hz, 3H).

**$^{19}F$ NMR (376 MHz, $CDCl_3$):** δ -62.53 (3F), -114.23 (1F).

**LRMS-ESI (*m/z*):** $[M+H]^+$ 509.15; $[M-H]^-$ 507.15.

#### (*S*)-1-(3-(Dimethylcarbamoyl)bicyclo[1.1.1]pentan-1-yl)-4-fluoro-2-(isoquinolin-4-yl)-*N*-(1-(4-(trifluoromethyl)phenyl)ethyl)-1*H*-benzo[*d*]imidazole-7-carboxamide:

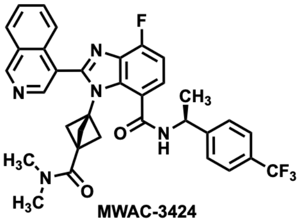


**MWAC-3424**

**Synthesized using General Experimental Procedure for Reduction and Cyclization to form Benzimidazole (B),** white powder (42 mg, 53%)

**$^1H$ NMR (400 MHz, DMSO-$d_6$):** δ 9.57 (s, 1H), 9.50 (d, *J* = 8.0 Hz, 1H), 8.71 (s, 1H), 8.32 (d, *J* = 8.0 Hz, 1H), 7.93 – 7.85 (m, 1H), 7.85 – 7.78 (m, 1H), 7.75 – 7.64 (m, 5H), 7.50 (dd, *J* = 8.0, 5.0 Hz, 1H), 7.29 (dd, *J* = 9.8, 8.4 Hz, 1H), 5.23 (m, *J* = 7.0 Hz, 1H), 2.61 (s, 6H), 2.13 – 1.98 (m, 6H), 1.52 (d, *J* = 7.0 Hz, 3H).

**$^{13}C$ NMR (126 MHz, DMSO-$d_6$):** δ 167.0, 166.1, 155.4, 154.7, 152.8, 152.5, 152.5, 149.1, 144.6, 135.1, 134.1, 132.7, 132.5, 132.1, 128.3, 127.7, 127.4, 126.9, 125.6, 125.3, 124.9, 124.0, 122.9, 120.2, 107.8, 55.4, 50.9, 50.9, 48.6, 36.4, 35.9, 35.9, 35.2, 22.5.

**$^{19}F$ NMR (376 MHz, DMSO-$d_6$**): δ -60.81 (3F), -125.54 (1F).

**LRMS-ESI (*m/z*):** $[M+H]^+$ 616.25; $[M-H]^-$ 614.25.

#### (*S*)-1-(3-(Dimethylcarbamoyl)bicyclo[1.1.1]pentan-1-yl)-2-(isoquinolin-4-yl)-*N*-methyl-*N*-(1-(4-(trifluoromethyl)phenyl)ethyl)-1*H*-benzo[*d*]imidazole-7-carboxamide:

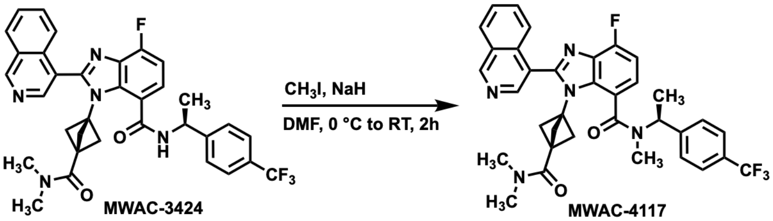


A 60% suspension of sodium hydride in mineral oil (0.600 mg, 0.015 mmol) was added to a solution of **MWAC-3424** (6.00 mg, 0.010 mmol) in anhydrous DMF (0.2 mL) at 0°C. The mixture was stirred at 0°C for 15 min then a 2M solution of methyl iodide (0.070 mL, 0.015 mmol) in THF was added dropwise. The mixture was stirred for 15 min at 0°C and then 1h at room temperature. The reaction was then quenched with water and extracted with EtOAc (3 X 20 mL). The combined organic layers were washed with 1M $KHSO_4$ (10 mL), a saturated solution of $K_2CO_3$ (10 mL) and brine (10 mL). After drying over $Na_2SO_4$, the solvent was evaporated under *vacuo* and was purified by reverse-phase chromatography ($H_2O$:$CH_3CN$) to afford **MWAC-4117** as white powder (6.0 mg, 99%).

**$^1H$ NMR (400 MHz, DMSO-$d_6$):** *atropisomers observed* δ 9.57 (d, *J* = 6.8 Hz, 1H), 8.78 – 8.63 (m, 1H), 8.39 – 8.28 (m, 1H), 8.01 – 7.58 (m, 7H), 7.53 (dd, *J* = 7.6, 4.3 Hz, 1H), 7.42 (t, *J* = 7.7 Hz, 1H), 7.30 – 7.02 (m, 1H), 6.02 (s, 1H), 3.51 (*atro-1*, s, 1.5H), 3.02 – 2.74 (*atro-2*, m, 4.5H), 2.66 (s, 3H), 2.35 – 1.91 (m, 6H), 1.65 (d, *J* = 8.2 Hz, 3H).

**$^{19}F$ NMR (376 MHz, DMSO-$d_6$):** δ -60.89 (3F).

**LRMS-ESI (*m/z*):** $[M+H]^+$ 612.2; $[M+HCOO^-]^-$ 657.0.

#### Methyl 4-fluoro-2-((3-(methylcarbamoyl)bicyclo[1.1.1]pentan-1-yl)amino)-3-nitrobenzoate:

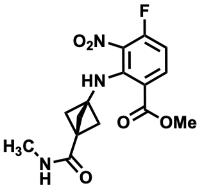


**Synthesized using General Experimental Procedure for SNAr Reaction (A),** yellow solid (72.0 mg, 46%).

**$^1H$ NMR (400 MHz, $CDCl_3$):** δ 8.51 (s, 1H), 8.09 (dd, *J* = 9.0, 6.2 Hz, 1H), 6.64 (t, *J* = 9.0 Hz, 1H), 5.59 (s, 1H), 3.90 (s, 3H), 2.79 (d, *J* = 4.9 Hz, 3H), 2.22 (s, 6H).

**$^{19}F$ NMR (376 MHz, $CDCl_3$):** δ -112.04 (1F).

**LRMS-ESI (*m/z*):** $[M+H]^+$ 338.15.

#### 4-Fluoro-2-((3-(methylcarbamoyl)bicyclo[1.1.1]pentan-1-yl)amino)-3-nitrobenzoic acid:

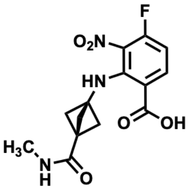


**Synthesized using General Experimental Procedure for Hydrolysis of Methyl Ester to Acid (F),** yellow solid (65.0 mg, 94%).

**$^1H$ NMR (400 MHz, Methanol-$d_4$):** δ 8.19 (dd, *J* = 9.0, 6.4 Hz, 1H), 6.80 (t, *J* = 9.2 Hz, 1H), 2.69 (s, 3H), 2.17 (s, 6H).

**$^{19}F$ NMR (376 MHz, Methanol-$d_4$):** δ -116.40 (1F).

**LRMS-ESI (*m/z*):** $[M+H]^+$ 324.00; $[M-H]^-$ 322.10.

##### (*S*)-3-((3-Fluoro-2-nitro-6-((1-(4-(trifluoromethyl)phenyl)ethyl)carbamoyl)phenyl)amino)-*N*-methylbicyclo[1.1.1]pentane-1-carboxamide:

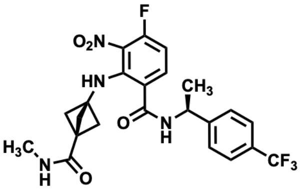


**Synthesized using General Experimental Procedure for Amide Coupling (C),** yellow oil (88.0 mg, 89%).

**$^1H$ NMR (400 MHz, $CDCl_3$):** δ 8.50 (d, *J* = 7.0 Hz, 1H), 8.13 (dd, *J* = 9.0, 6.0 Hz, 1H), 7.63 (d, *J* = 8.2 Hz, 2H), 7.48 (d, *J* = 8.2 Hz, 2H), 7.07 (t, *J* = 8.9 Hz, 1H), 5.72 (s, 1H), 5.43 – 5.35 (m, 1H), 5.30 (app p, *J* = 7.1 Hz, 1H), 2.75 (d, *J* = 4.9 Hz, 3H), 1.92 (s, 6H), 1.59 (d, *J* = 6.7 Hz, 3H).

**$^{19}F$ NMR (376 MHz, $CDCl_3$):** δ -62.53 (3F); -114.19 (1F).

**LRMS-ESI (*m/z*):** $[M+H]^+$ 495.10; $[M-H]^-$ 493.05.

##### (*S*)-3-((2-Amino-3-fluoro-6-((1-(4-(trifluoromethyl)phenyl)ethyl)carbamoyl)phenyl)amino)-*N*-methylbicyclo[1.1.1]pentane-1-carboxamide:

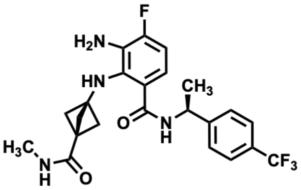


**Synthesized using General Experimental Procedure for Reduction of Nitro to Amine using $SnCl_2$,** brown solid (81.0 mg, 98%).

**$^1H$ NMR (400 MHz, DMSO-$d_6$):** δ 9.19 (d, *J* = 7.5 Hz, 1H), 7.69 (d, *J* = 8.1 Hz, 2H), 7.60 (d, *J* = 8.1 Hz, 2H), 7.55 – 7.48 (m, 1H), 6.94 – 6.85 (m, 2H), 5.66 (s, 1H), 5.14 (p, *J* = 6.7 Hz, 1H), 4.85 (s, 2H), 2.69 (s, 3H), 1.76 (s, 6H), 1.47 (d, *J* = 7.0 Hz, 3H).

**$^{19}F$ NMR (376 MHz, DMSO-$d_6$):** δ -60.80 (3F), -128.54 (1F).

**LRMS-ESI (*m/z*):** $[M+H]^+$ 465.20; $[M-H]^-$ 463.05.

##### (*S*)-4-Fluoro-2-(isoquinolin-4-yl)-1-(3-(methylcarbamoyl)bicyclo[1.1.1]pentan-1-yl)-*N*-(1-(4-(trifluoromethyl)phenyl)ethyl)-1*H*-benzo[*d*]imidazole-7-carboxamide:

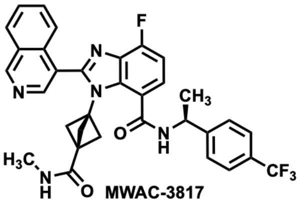


**MWAC-3817**

**Synthesized using General Experimental Procedure for Cyclization to form Benzimidazole using Acidic Condition (G),** white powder (57.0 mg, 56%).

**$^1H$ NMR (400 MHz, DMSO-$d_6$):** δ 9.56 (s, 1H), 9.42 (d, *J* = 7.7 Hz, 1H), 8.70 (s, 1H), 8.36 – 8.29 (m, 1H), 7.93 – 7.74 (m, 3H), 7.74 – 7.59 (m, 4H), 7.50 (d, *J* = 4.8 Hz, 1H), 7.47 – 7.42 (m, 1H), 7.26 (dd, *J* = 9.9, 8.3 Hz, 1H), 5.25 – 5.17 (m, 1H), 2.39 (d, *J* = 4.6 Hz, 3H), 2.03 – 1.87 (m, 6H), 1.52 (d, *J* = 7.0 Hz, 3H).

**$^{13}C$ NMR (126 MHz, DMSO-$d_6$):** δ 167.2, 166.9, 155.3, 154.6, 152.7, 149.1, 144.6, 144.5, 135.2, 134.1, 132.6, 132.5, 132.0, 128.3, 127.6, 127.3, 126.9, 125.6, 125.3, 124.1, 123.9, 122.9, 120.4, 107.6, 54.4, 49.8, 48.6, 35.5, 35.4, 25.2, 22.0, 22.0, 22.0.

**$^{19}F$ NMR (376 MHz, DMSO-$d_6$):** δ -60.79 (3F), -125.76 (1F).

**LRMS-ESI (*m/z*):** $[M+H]^+$ 602.27; $[M-H]^-$ 600.23.

##### Methyl 2-((3-(2-(dimethylamino)-2-oxoethyl)bicyclo[1.1.1]pentan-1-yl)amino)-4-fluoro-3-nitrobenzoate:

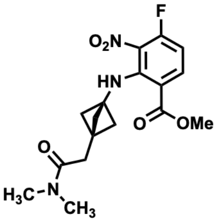


**Synthesized using General Experimental Procedure for SNAr Reaction (A),** yellow oil (156 mg, 55%)

**$^1H$ NMR (400 MHz, $CDCl_3$):** δ 8.48 (s, 1H), 8.08 (dd, *J* = 9.0, 6.2 Hz, 1H), 6.61 (t, *J* = 9.0 Hz, 1H), 3.90 (s, 3H), 2.98 (s, 3H), 2.93 (s, 3H), 2.62 (s, 2H), 2.02 (s, 6H).

**$^{19}F$ NMR (376 MHz, $CDCl_3$):** δ -112.31 (1F).

**LRMS-ESI (*m/z*):** $[M+H]^+$ 366.10.

##### 2-((3-(2-(Dimethylamino)-2-oxoethyl)bicyclo[1.1.1]pentan-1-yl)amino)-4-fluoro-3-nitrobenzoic acid:

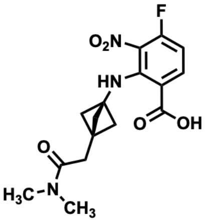


**Synthesized using General Experimental Procedure for Hydrolysis of Methyl Ester to Acid (F),** yellow solid (92.0 mg, 61%).

**$^1H$ NMR (400 MHz, Methanol-$d_4$):** δ 8.18 (dd, *J* = 9.0, 6.4 Hz, 1H), 6.76 (t, *J* = 9.0 Hz, 1H), 3.02 (s, 3H), 2.91 (s, 3H), 2.64 (s, 2H), 1.94 (s, 6H).

**$^{19}F$ NMR (376 MHz, Methanol-$d_4$):** δ -116.83 (1F).

LRMS-ESI (*m/z*): $[M+H]^+$ 352.15; $[M-H]^-$ 350.10.

##### (*S*)-2-((3-(2-(Dimethylamino)-2-oxoethyl)bicyclo[1.1.1]pentan-1-yl)amino)-4-fluoro-3-nitro-*N*-(1-(4-(trifluoromethyl)phenyl)ethyl)benzamide:

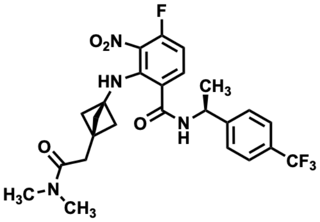


**Synthesized using General Experimental Procedure for Amide Coupling (C),** orange solid (100 mg, 73%).

**$^1H$ NMR (400 MHz, $CDCl_3$):** δ 9.09 (d, *J* = 7.0 Hz, 1H), 8.21 (dd, *J* = 9.0, 6.0 Hz, 1H), 7.60 (d, *J* = 8.1 Hz, 2H), 7.47 (d, *J* = 8.0 Hz, 2H), 7.07 (d, *J* = 9.0 Hz, 1H), 5.45 (s, 1H), 5.34 – 5.23 (m, 1H), 2.88 (s, 6H), 2.49 (s, 2H), 1.68 (d, *J* = 1.1 Hz, 6H), 1.59 (d, *J* = 7.2 Hz, 3H).

**$^{19}F$ NMR (376 MHz, $CDCl_3$):** δ -62.49 (3F), -114.53 (1F).

**LRMS-ESI (*m/z*):** $[M+H]^+$ 523.20; $[M-H]^-$ 521.15.

##### (*S*)-1-(3-(2-(Dimethylamino)-2-oxoethyl)bicyclo[1.1.1]pentan-1-yl)-4-fluoro-2-(isoquinolin-4-yl)-*N*-(1-(4-(trifluoromethyl)phenyl)ethyl)-1*H*-benzo[*d*]imidazole-7-carboxamide:

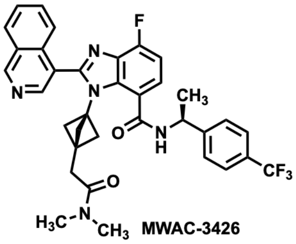


MWAC-3426

**Synthesized using General Experimental Procedure for Reduction and Cyclization to form Benzimidazole (B),** white powder (32.0 mg, 44%)

**$^1H$ NMR (400 MHz, DMSO-$d_6$):** δ 9.55 (s, 1H), 9.42 (d, *J* = 7.8 Hz, 1H), 8.67 (d, *J* = 2.9 Hz, 1H), 8.31 (d, *J* = 8.1 Hz, 1H), 7.88 (t, *J* = 7.6 Hz, 1H), 7.81 (t, *J* = 8.1 Hz, 1H), 7.77 – 7.64 (m, 5H), 7.48 – 7.39 (m, 1H), 7.25 (dd, *J* = 9.9, 8.3 Hz, 1H), 5.20 (app p, *J* = 7.1 Hz, 1H), 2.71 (s, 3H), 2.65 (s, 3H), 2.27 – 2.09 (m, 2H), 1.79 – 1.64 (m, 6H), 1.52 (d, *J* = 7.0 Hz, 3H).

**$^{13}C$ NMR (126 MHz, DMSO-$d_6$):** δ 169.7, 167.4, 154.9, 153.2, 153.0, 149.7, 145.0, 135.6, 135.6, 134.6, 133.1, 132.9, 132.4, 128.7, 128.7, 128.1, 127.9, 127.8, 127.6, 126.1, 125.8, 125.8, 124.5, 123.6, 123.4, 108.0, 107.9, 54.9, 51.1, 49.1, 37.1, 34.8, 33.0, 32.7, 22.6.

**$^{19}F$ NMR (376 MHz, DMSO-$d_6$):** δ -60.80 (3F), -125.95 (1F).

**LRMS-ESI (*m/z*):** $[M+H]^+$ 628.20; $[M-H]^-$ 630.20.

##### Methyl 2-((5-(dimethylcarbamoyl)-3-oxabicyclo[3.1.1]heptan-1-yl)amino)-4-fluoro-3-nitrobenzoate:

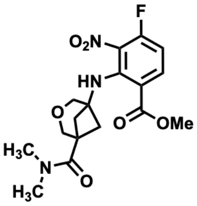


**Synthesized using General Experimental Procedure for SNAr Reaction (A),** yellow solid (73.0 mg, 35%).

**$^1H$ NMR (400 MHz, $CDCl_3$):** δ 8.08 (dd, *J* = 9.0, 6.3 Hz, 1H), 7.94 (s, 1H), 6.66 (t, *J* = 8.9 Hz, 1H), 3.90 (s, 3H), 3.83 (s, 2H), 3.80 (s, 2H), 2.95 (s, 3H), 2.88 (s, 3H), 2.37 – 2.23 (m, 4H).

**$^{19}F$ NMR (376 MHz, $CDCl_3$):** δ -112.63 (1F).

**LRMS-ESI (*m/z*):** $[M+H]^+$ 382.10.

##### 2-((5-(Dimethylcarbamoyl)-3-oxabicyclo[3.1.1]heptan-1-yl)amino)-4-fluoro-3-nitrobenzoic acid:

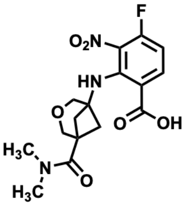


**Synthesized using General Experimental Procedure for Hydrolysis of Methyl Ester to Acid (F),** yellow solid (61.0 mg, 90%).

**$^1H$ NMR (400 MHz, DMSO-$d_6$):** δ 13.76 (s, 1H), 8.13 (dd, *J* = 9.0, 6.6 Hz, 1H), 8.03 (s, 1H), 7.00 (t, *J* = 9.3 Hz, 1H), 3.70 (s, 2H), 3.67 (s, 2H), 2.86 (s, 3H), 2.74 (s, 3H), 2.24 – 2.15 (m, 2H), 2.13 – 2.04 (m, 2H).

**$^{19}F$ NMR (376 MHz, DMSO-$d_6$):** δ -115.85 (1F).

**LRMS-ESI (*m/z*):** $[M+H]^+$ 368.05; $[M-H]^-$ 366.05.

##### (*S*)-5-((3-Fluoro-2-nitro-6-((1-(4-(trifluoromethyl)phenyl)ethyl)carbamoyl)phenyl)amino)-*N*,*N*-dimethyl-3-oxabicyclo[3.1.1]heptane-1-carboxamide:

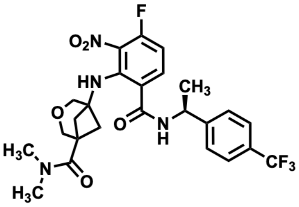


**Synthesized using General Experimental Procedure for Amide Coupling (C),** yellow sticky solid (86.0 mg, 98%).

**$^1H$ NMR (400 MHz, $CDCl_3$):** *atropisomers observed* δ 8.50 (d, *J* = 7.4 Hz, 1H), 8.22 (dd, *J* = 9.0, 6.0 Hz, 1H), 7.63 (d, *J* = 8.2 Hz, 2H), 7.51 (d, *J* = 8.2 Hz, 2H), 7.14 (t, *J* = 8.9 Hz, 1H), 5.38 – 5.27 (m, 1H), 5.05 (s, 1H), 3.81 – 3.67 (m, 3H), 3.60 (dd, *J* = 9.4, 1.8 Hz, 1H), 2.80 (s, 6H), 2.02 – 1.96 (m, 1H), 1.92 (d, *J* = 9.1 Hz, 1H), 1.83 (d, *J* = 9.0 Hz, 1H), 1.76 – 1.66 (m, 1H), 1.61 (d, *J* = 7.0 Hz, 3H).

**$^{19}F$ NMR (376 MHz, $CDCl_3$):** δ -62.53 (3F), -113.93 (1F).

**LRMS-ESI (*m/z*):** $[M+H]^+$ 539.20; $[M-H]^-$ 537.15.

##### (*S*)-1-(5-(Dimethylcarbamoyl)-3-oxabicyclo[3.1.1]heptan-1-yl)-4-fluoro-2-(isoquinolin-4-yl)-*N*-(1-(4-(trifluoromethyl)phenyl)ethyl)-1*H*-benzo[*d*]imidazole-7-carboxamide:

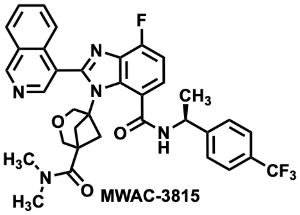


**MWAC-3815**

**Synthesized using General Experimental Procedure for Reduction and Cyclization to form Benzimidazole (B),** white powder (22.0 mg, 31%).

**$^1H$ NMR (400 MHz, $CD_3CN$):** δ 9.20 (s, 1H), 8.34 (s, 1H), 7.95 (d, *J* = 8.0 Hz, 1H), 7.59 – 7.47 (m, 4H), 7.44 (s, 4H), 7.22 (s, 1H), 6.84 (dd, *J* = 9.8, 8.4 Hz, 1H), 5.02 (app p, *J* = 7.0 Hz, 1H), 4.02 – 3.74 (m, 1H), 3.57 – 3.13 (m, 2H), 3.12 – 2.95 (m, 1H), 2.37 (s, 6H), 2.26 – 2.01 (m, 3H), 1.75 – 1.59 (m, 1H), 1.32 (s, 3H).

**$^{13}C$ NMR (126 MHz, DMSO-$d_6$):** δ 169.5, 167.1, 154.7, 152.9, 151.6, 148.7, 144.6, 134.0, 132.8, 131.9, 128.2, 127.6, 127.3, 127.2, 127.0, 126.9, 126.9, 126.9, 126.9, 125.7, 125.4, 123.0, 120.2, 107.2, 107.1, 69.7, 68.2, 56.5, 54.9, 48.5, 43.6, 36.2, 35.2, 29.0, 21.9.

**$^{19}F$ NMR (376 MHz, DMSO-$d_6$):** δ -60.79 (3F), -125.79 (1F).

**LRMS-ESI (*m/z*):** $[M+H]^+$ 646.25; $[M-H]^-$ 644.15.

##### Methyl 2-((1-(dimethylcarbamoyl)-2-oxabicyclo[2.1.1]hexan-4-yl)amino)-4-fluoro-3-nitrobenzoate:

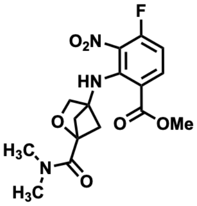


**Synthesized using General Experimental Procedure for SNAr Reaction (A),** yellow solid (75.0 mg, 26%).

**$^1H$ NMR (400 MHz, $CDCl_3$):** δ 8.21 (s, 1H), 8.11 (dd, *J* = 9.0, 6.2 Hz, 1H), 6.74 (t, *J* = 8.9 Hz, 1H), 3.91 (s, 3H), 3.76 (s, 2H), 3.13 (s, 3H), 2.92 (s, 3H), 2.23 – 2.09 (m, 4H).

**$^{19}F$ NMR (376 MHz, $CDCl_3$):** δ -112.01 (1F).

**LRMS-ESI (*m/z*):** $[M+H]^+$ 368.05.

**2-((1-(Dimethylcarbamoyl)-2-oxabicyclo[2.1.1]hexan-4-yl)amino)-4-fluoro-3-nitrobenzoic acid:**

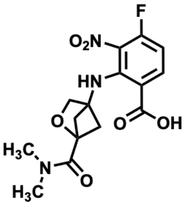


**Synthesized using General Experimental Procedure for Hydrolysis of Methyl Ester to Acid (F),** yellow solid (64.0 mg, 89%).

**$^1H$ NMR (400 MHz, Methanol-$d_4$):** δ 8.23 (dd, *J* = 9.1, 6.4 Hz, 1H), 6.92 (t, *J* = 9. Hz, 1H), 3.74 (s, 2H), 3.16 (s, 3H), 2.92 (s, 3H), 2.15 – 2.09 (m, 4H).

**$^{19}F$ NMR (376 MHz, Methanol-$d_4$):** δ -116.97 (1F).

**LRMS-ESI (*m/z*):** $[M+H]^+$ 354.00; $[M-H]^-$ 352.05.

**(*S*)-4-((3-Fluoro-2-nitro-6-((1-(4-(trifluoromethyl)phenyl)ethyl)carbamoyl)phenyl)amino)-*N*,*N*-dimethyl-2-oxabicyclo[2.1.1]hexane-1-carboxamide:**

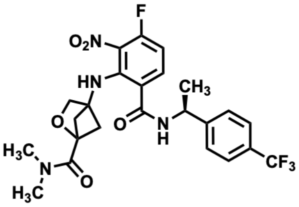


**Synthesized using General Experimental Procedure for Amide Coupling (C),** yellow sticky solid (92.0 mg, 97%).

**$^1H$ NMR (400 MHz, $CDCl_3$):** δ 8.53 (d, *J* = 7.3 Hz, 1H), 8.18 (dd, *J* = 9.0, 6.0 Hz, 1H), 7.62 (d, *J* = 8.2 Hz, 2H), 7.49 (d, *J* = 8.2 Hz, 2H), 7.14 (t, *J* = 8.8 Hz, 1H), 5.52 (s, 1H), 5.36 – 5.25 (m, 1H), 3.66 (dd, *J* = 5.5, 0.8 Hz, 1H), 3.52 (d, *J* = 5.5 Hz, 1H), 3.01 (s, 3H), 2.86 (s, 3H), 1.91 – 1.77 (m, 4H), 1.59 (d, *J* = 7.0 Hz, 3H).

**$^{19}F$ NMR (376 MHz, $CDCl_3$):** δ -62.55 (3F), -114.07 (1F).

**LRMS-ESI (*m/z*):** $[M+H]^+$ 525.10; $[M-H]^-$ 523.15.

**(*S*)-1-(1-(Dimethylcarbamoyl)-2-oxabicyclo[2.1.1]hexan-4-yl)-4-fluoro-2-(isoquinolin-4-yl)-*N*-(1-(4-(trifluoromethyl)phenyl)ethyl)-1*H*-benzo[*d*]imidazole-7-carboxamide:**

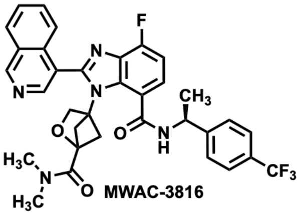


**MWAC-3816**

**Synthesized using General Experimental Procedure for Reduction and Cyclization to form Benzimidazole (B),** white powder (24.0 mg, 36%).

**$^1H$ NMR (400 MHz, DMSO-$d_6$):** *atropisomers observed* δ 9.57 (s, 1H), 9.50 (d, *J* = 8.0 Hz, 1H), 8.80 (d, *J* = 9.0 Hz, 1H), 8.31 (d, *J* = 8.1 Hz, 1H), 7.96 – 7.78 (m, 3H), 7.77 – 7.62 (m, 4H), 7.57 – 7.44 (m, 1H), 7.35 – 7.24 (m, 1H), 5.32 – 5.15 (m, 1H), 4.41 (*atro-1*, d, *J* = 5.0 Hz, 0.5H), 4.18 (*atro-2*, d, *J* = 4.9 Hz, 0.5H), 4.06 (dd, *J* = 13.2, 5.1 Hz, 1H), 2.76 (*atro-1,* s, 1.5H), 2.66 (*atro-2,* s, 1.5H), 2.59 (*atro-1,* s, 1.5H), 2.51 (*atro-2,* s, 1.5H), 2.33 (*atro-1*, dd, *J* = 4.6, 2.5 Hz, 0.5H), 2.18 (*atro-2,* d, *J* = 6.9 Hz, 0.5H), 2.00 – 1.91 (*atro-1,* m, 0.5H), 1.79 (*atro-2,* d, *J* = 6.7 Hz, 0.5H), 1.73 (*atro-1,* d, *J* = 7.1 Hz, 0.5H), 1.56 (*atro-2,* d, *J* = 10.4 Hz, 0.5H), 1.49 (d, *J* = 7.5 Hz, 3H), 1.22 – 1.15 (*atro-1,* m, 0.5H), 1.11 – 1.01 (*atro-2,* m, 0.5H).

**$^{13}C$ NMR (126 MHz, DMSO-$d_6$):** δ 167.0, 164.6, 155.4, 154.8, 152.9, 152.0, 149.1, 148.9, 143.9, 134.8, 133.8, 132.9, 132.7, 132.0, 128.4, 128.2, 127.5, 126.9, 125.3, 124.7, 124.3, 122.9, 122.8, 119.9, 107.6, 81.8, 67.1, 60.7, 48.3, 47.5, 47.1, 35.6, 34.9, 22.8.

**$^{19}F$ NMR (376 MHz, DMSO-$d_6$):** δ -60.80 (3F), -125.55 (1F).

**LRMS-ESI (*m/z*):** $[M+H]^+$ 630.15; $[M-H]^-$ 632.35.

##### Methyl 2-((1-(dimethylcarbamoyl)-3-methyl-2-oxabicyclo[2.1.1]hexan-4-yl)amino)-4-fluoro-3-nitrobenzoate:

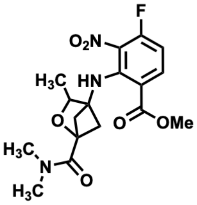


**Synthesized using General Experimental Procedure for SNAr Reaction (A),** yellow solid (72.0 mg, 32%).

**$^1H$ NMR (400 MHz, $CDCl_3$):** δ 8.12 (dd, $J$ = 9.0, 6.2 Hz, 1H), 7.86 (s, 1H), 6.78 (t, $J$ = 8.9 Hz, 1H), 4.21 (q, $J$ = 6.2 Hz, 1H), 3.92 (s, 3H), 3.12 (s, 3H), 2.90 (s, 3H), 2.37 – 2.16 (m, 1H), 2.15 – 2.10 (m, 2H), 2.04 (d, $J$ = 7.4 Hz, 1H), 1.18 (d, $J$ = 6.2 Hz, 3H).

**$^{19}F$ NMR (376 MHz, $CDCl_3$):** δ -111.95 (1F).

**LRMS-ESI (*m/z*):** $[M+H]^+$ 382.10.

##### 2-((1-(Dimethylcarbamoyl)-3-methyl-2-oxabicyclo[2.1.1]hexan-4-yl)amino)-4-fluoro-3-nitrobenzoic acid:

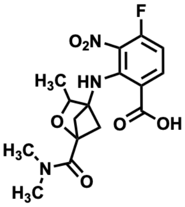


**Synthesized using General Experimental Procedure for Hydrolysis of Methyl Ester to Acid (F),** yellow solid (69 mg, 99%).

**$^1H$ NMR (400 MHz, $CDCl_3$):** δ 8.20 (dd, $J$ = 9.0, 6.2 Hz, 1H), 8.12 – 7.89 (m, 1H), 6.80 (t, $J$ = 8.9 Hz, 1H), 4.23 (q, $J$ = 6.2 Hz, 1H), 3.18 (s, 3H), 2.95 (s, 3H), 2.33 – 2.23 (m, 1H), 2.20 – 2.14 (m, 2H), 2.08 (d, $J$ = 7.4 Hz, 1H), 1.22 (d, $J$ = 6.2 Hz, 3H).

**$^{19}F$ NMR (376 MHz, $CDCl_3$):** δ -112.09 (1F).

**LRMS-ESI (*m/z*):** $[M+H]^+$ 368.05; $[M-H]^-$ 366.00.

##### 4-((3-Fluoro-2-nitro-6-(((*S*)-1-(4-(trifluoromethyl)phenyl)ethyl)carbamoyl)phenyl)amino)-*N*,*N*,3-trimethyl-2-oxabicyclo[2.1.1]hexane-1-carboxamide:

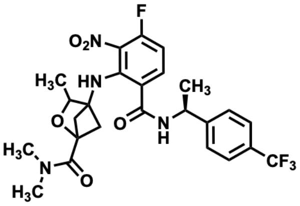


**Synthesized using General Experimental Procedure for Amide Coupling (C),** yellow sticky solid (98 mg, 97%). *Mixture of diastereomers were obtained.*

**$^1H$ NMR (400 MHz, $CDCl_3$):** δ 8.45 (t, $J$ = 7.4 Hz, 1H), 8.25 – 8.15 (m, 1H), 7.62 (dd, $J$ = 15.5, 8.2 Hz, 2H), 7.52 (d, $J$ = 8.2 Hz, 1H), 7.46 (d, $J$ = 8.2 Hz, 1H), 7.15 (td, $J$ = 8.9, 2.5 Hz, 1H), 5.42 (d, $J$ = 36.8 Hz, 1H), 5.47 (*dia-1,* s, 0.5H), 5.37 (*dia-2,* s, 0.5H), 5.30 (q, $J$ = 7.0 Hz, 1H), 4.14 – 4.12 (*dia-1*, m, 0.5H), 3.61 (*dia-2*, q, $J$ = 6.2 Hz, 0.5H), 3.05 (*dia-1,* s, 1.5H), 2.97 (*dia-2,* s, 1.5H), 2.86 (*dia-1,* s, 1.5H), 2.83 (*dia-2*, s, 1.5H), 1.94 – 1.72 (m, 2H), 1.72 – 1.54 (m, 2H), 1.17 (dd, $J$ = 6.2, 3.8 Hz, 3H).

**$^{19}F$ NMR (376 MHz, $CDCl_3$):** δ -62.57 (3F), -113.96 (1F).

**LRMS-ESI (*m/z*):** $[M+H]^+$ 539.10; $[M-H]^-$ 537.20.

##### 4-((2-Amino-3-fluoro-6-(((*S*)-1-(4-(trifluoromethyl)phenyl)ethyl)carbamoyl)phenyl)amino)-*N*,*N*-3-trimethyl-2-oxabicyclo[2.1.1]hexane-1-carboxamide:

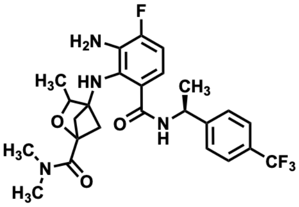


**Synthesized using General Experimental Procedure for Reduction of Nitro to Amine using $SnCl_2$,** yellow sticky solid (88.0 mg, 95%).

**$^1H$ NMR (400 MHz, $CDCl_3$**): δ 7.60 (d, *J* = 8.2 Hz, 2H), 7.49 (dd, *J* = 8.0, 4.3 Hz, 2H), 6.80 (d, *J* = 8.0 Hz, 2H), 6.51 (t, *J* = 8.4 Hz, 1H), 5.57 (d, *J* = 11.6 Hz, 1H), 5.27 – 5.15 (m, 1H), 4.15 – 4.06 (m, 1H), 4.03 (s, 2H), 2.85 (s, 3H), 2.79 (s, 3H), 2.00 – 1.86 (m, 2H), 1.75 – 1.70 (m, 2H), 1.58 (dd, *J* = 7.0, 1.2 Hz, 3H), 1.33 (*dia-1*, d, *J* = 6.2 Hz, 1.5H), 1.23 (*dia-*2, d, *J* = 6.2 Hz, 1.5H).

**$^{19}F$ NMR (376 MHz, $CDCl_3$)**: δ -62.49 (3F), -127.84 (1F).

##### 1-(1-(Dimethylcarbamoyl)-3-methyl-2-oxabicyclo[2.1.1]hexan-4-yl)-4-fluoro-2-(isoquinolin-4-yl)-*N*-((*S*)-1-(4-(trifluoromethyl)phenyl)ethyl)-1*H*-benzo[*d*]imidazole-7-carboxamide:

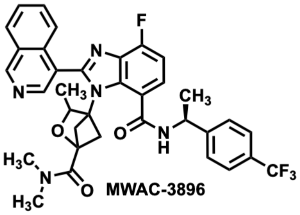


MWAC-3896

**Synthesized using General Experimental Procedure for Cyclization to form Benzimidazole using Acidic Condition (G),** white powder (32.0 mg, 63%).

**$^1H$ NMR (400 MHz, DMSO-$d_6$):** *diastereomers observed* δ 9.57 (s, 1H), 9.50 (d, *J* = 7.7 Hz, 1H), 8.85 (*dia-1*, d, *J* = 2.3 Hz, 0.5H), 8.72 (*dia-2*, d, *J* = 2.5 Hz, 0.5H), 8.31 (t, *J* = 8.4 Hz, 1H), 7.91 – 7.77 (m, 2H), 7.77 – 7.62 (m, 4H), 7.60 – 7.46 (m, 1H), 7.45 – 7.26 (m, 2H), 5.32 – 5.11 (m, 1H), 5.03 – 4.72 (m, 1H), 2.84 – 2.54 (m, 6H), 2.61 – 2.53 (m, 1H), 2.39 – 2.08 (m, 1H), 1.60 – 1.43 (m, 3H), 1.37 – 1.28 (m, 1H), 1.25 – 1.15 (*dia-1,* m, 1.5H), 1.03 (*dia-2,* d, *J* = 6.1 Hz, 1.5H), 0.54 – 0.40 (m, 1H).

**$^{19}F$ NMR (376 MHz, DMSO-$d_6$):** δ -60.81 (3F), -126.24 (1F).

**LRMS-ESI (*m/z*):** $[M+H]^+$ 646.30; $[M-H]^-$ 644.35.

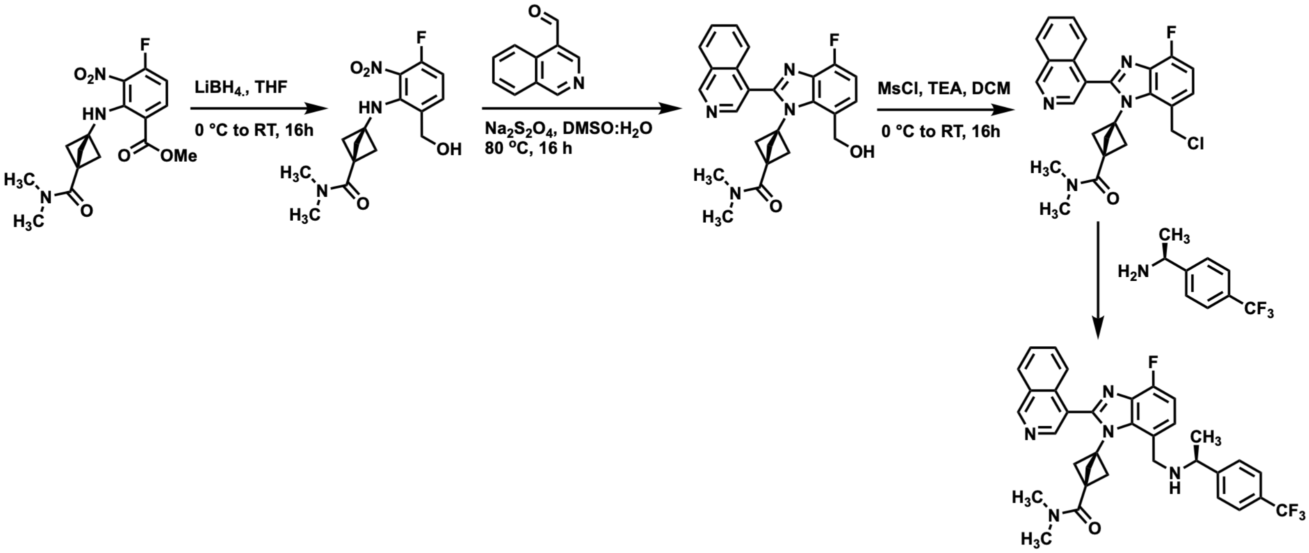


***Scheme 7b. Synthesis of benzimidazole with amide-to-amine attachment of the west side moiety and benzimidazole fluorination to target the back pocket***

**(3-((3-Fluoro-6-(hydroxymethyl)-2-nitrophenyl)amino)-N,N-dimethylbicyclo[1.1.1]pentane-1-carboxamide:**

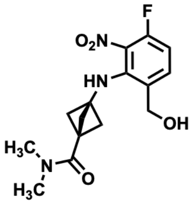


To a solution of methyl 2-((3-(dimethylcarbamoyl)bicyclo[1.1.1]pentan-1-yl)amino)-4-fluoro-3-nitrobenzoate (400 mg, 1.14 mmol) in THF (15.2 mL), a 4M solution of lithium borohydride (0.427 mL, 1.71 mmol) in THF was added dropwise at 0 ºC. The mixture was stirred 30 min at 0 °C and then warmed to room temperature and stirred for 16 h. The reaction was quenched with water (5 mL) and extracted with EtOAc (3 X 50 mL). The combined organic layers were washed with brine (50 mL), dried over $Na_2SO_4$ and evaporated under *vacuo* to afford crude material, which was carried to the next step without further purification (342 mg, 93%).

**$^1H$ NMR (400 MHz, $CDCl_3$):** δ 7.47 (dd, $J$ = 8.6, 5.9 Hz, 1H), 6.95 (t, $J$ = 8.9 Hz, 1H), 5.02 (s, 1H), 4.72 (s, 2H), 3.00 (s, 3H), 2.89 (s, 3H), 2.59 (s, 1H), 2.15 (d, $J$ = 5.4 Hz, 6H).

**$^{19}F$ NMR (376 MHz, $CDCl_3$):** δ -121.56 (1F).

**LRMS-ESI (*m/z*):** $[M+H]^+$ 324.15; $[M-H]^-$ 322.10.

##### 3-(4-Fluoro-7-(hydroxymethyl)-2-(isoquinolin-4-yl)-1*H*-benzo[d]imidazol-1-yl)-*N*,*N*-dimethylbicyclo[1.1.1]pentane-1-carboxamide:

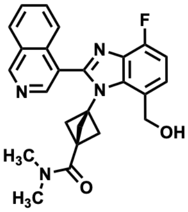


**Synthesized using General Experimental Procedure for Reduction and Cyclization to form Benzimidazole (B),** (136 mg, 68%) as a white solid.

**$^1H$ NMR (400 MHz, $CDCl_3$):** δ 9.34 (s, 1H), 8.65 (s, 1H), 8.10 – 7.98 (m, 1H), 7.75 – 7.62 (m, 3H), 7.35 – 7.25 (m, 1H), 7.01 (t, *J* = 8.8 Hz, 1H), 5.06 (s, 2H), 2.85 (s, 3H), 2.79 (s, 3H), 2.44 (dd, *J* = 9.4, 2.1 Hz, 3H), 2.32 (dd, *J* = 9.4, 2.1 Hz, 3H), 1.78 (s, 1H).

**$^{19}F$ NMR (376 MHz, $CDCl_3$):** δ -128.29 (1F).

**LRMS-ESI (*m/z*):** $[M+H]^+$ 431.10.

##### 3-(7-(Chloromethyl)-4-fluoro-2-(isoquinolin-4-yl)-1*H*-benzo[d]imidazol-1-yl)-*N*,*N*-dimethylbicyclo[1.1.1]pentane-1-carboxamide:

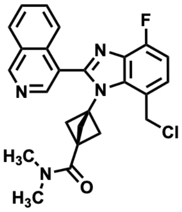


Triethylamine (0.069 mL, 0.490 mmol) and methanesulfonyl chloride (0.031 mL, 0.390 mmol) were added to a solution of 3-(4-fluoro-7-(hydroxymethyl)-2-(isoquinolin-4-yl)-1*H*-benzo[*d*]imidazol-1-yl)-*N*,*N*-dimethylbicyclo[1.1.1]pentane-1-carboxamide (85.0 mg, 0.200 mmol) in $CH_2Cl_2$ (3.90 mL) at 0 ºC. The mixture was stirred 30 min at 0°C and then at room temperature for 4h. The mixture diluted with DCM (50 mL) and washed with water (30 mL) and brine (30 mL). After drying over $Na_2SO_4$ the solvent was evaporated under *vacuo* to afford crude 3-(7-(chloromethyl)-4-fluoro-2-(isoquinolin-4-yl)-1H-benzo[d]imidazol-1-yl)-N,N-dimethylbicyclo[1.1.1]pentane-1-carboxamide as a sticky solid, which was used in the next step without further purification (85.0 mg, 96%).

**$^1H$ NMR (400 MHz, $CDCl_3$):** δ 9.55 (s, 1H), 8.77 (s, 1H), 8.27 (d, *J* = 8.2 Hz, 1H), 8.00 – 7.93 (m, 1H), 7.87 (dd, *J* = 14.0, 7.2 Hz, 2H), 7.44 (dd, *J* = 8.4, 5.0 Hz, 1H), 7.13 (t, *J* = 8.7 Hz, 1H), 5.09 (s, 2H), 2.92 (s, 3H), 2.83 (s, 3H), 2.50 (dd, *J* = 9.5, 2.3 Hz, 3H), 2.40 (dd, *J* = 9.5, 2.3 Hz, 3H).

**$^{19}F$ NMR (376 MHz, $CDCl_3$):** δ -125.76 (1F).

**LRMS-ESI (*m/z*):** $[M+H]^+$ 449.25.

##### (*S*)-3-(4-Fluoro-2-(isoquinolin-4-yl)-7-(((1-(4-(trifluoromethyl)phenyl)ethyl)amino)methyl)-1*H*-benzo[*d*]imidazol-1-yl)-*N*,*N*-dimethylbicyclo[1.1.1]pentane-1-carboxamide:

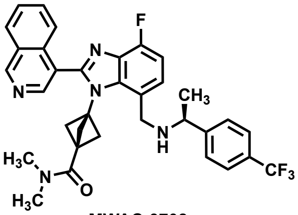


**MWAC-3708**

A solution of 3-(7-(chloromethyl)-4-fluoro-2-(isoquinolin-4-yl)-1*H*-benzo[*d*]imidazol-1-yl)-*N*,*N*-dimethylbicyclo[1.1.1]pentane-1-carboxamide (42.0 mg, 0.094 mmol) in dioxane (5.00 mL) was added dropwise to a solution of (*S*)-1-(4-(trifluoromethyl)phenyl)ethan-1-amine (53.0 mg, 0.280 mmol), potassium iodide (16.0 mg, 0.094 mmol) and triethylamine (39.0 mL, 0.280 mmol) in dioxane (1.00 mL). The mixture was heated to 50°C and stirred for 16h. The reaction mixture was evaporated under v*acuo* and purified using column chromatography (DCM:MeOH) to afford (*S*)-3-(4-fluoro-2-(isoquinolin-4-yl)-7-(((1-(4-

(trifluoromethyl)phenyl)ethyl)amino)methyl)-1*H*-benzo[d]imidazol-1-yl)-*N*,*N*-dimethylbicyclo[1.1.1]pentane-1-carboxamide as a white powder (6.0 mg, 11%, 90% purity by HPLC).

**$^{1}H$ NMR (400 MHz, DMSO-$d_6$):** δ 9.54 (s, 1H), 8.67 (d, *J* = 12.6 Hz, 1H), 8.31 (d, *J* = 7.7 Hz, 1H), 7.91 – 7.76 (m, 2H), 7.73 – 7.66 (m, 3H), 7.65 – 7.48 (m, 4H), 7.19 (t, *J* = 8.1 Hz, 1H), 4.01 – 3.79 (m, 3H), 2.69 (s, 3H), 2.65 (s, 3H), 2.06 – 1.97 (m, 3H), 1.94 – 1.83 (m, 3H), 1.35 (d, *J* = 6.2 Hz, 3H).

**$^{13}C$ NMR (101 MHz, DMSO-$d_6$):** δ 166.0, 154.4, 153.4, 152.1, 151.0, 150.9, 144.7, 136.7, 134.4, 132.3, 131.9, 128.3, 128.2, 127.5, 127.3, 125.7, 125.2, 124.4, 124.0, 123.9, 123.0, 108.2, 69.7, 56.7, 56.5, 50.6, 48.6, 36.6, 35.9, 35.8, 35.3, 29.0, 24.0, 22.0.

**$^{19}F$ NMR (376 MHz, DMSO-$d_6$):** δ -60.76 (3F), -131.76 (1F).

**LRMS-ESI (*m/z*):** $[M+H]^{+}$ 602.20; $[M+HCOO^{-}]^{-}$ 646.20.

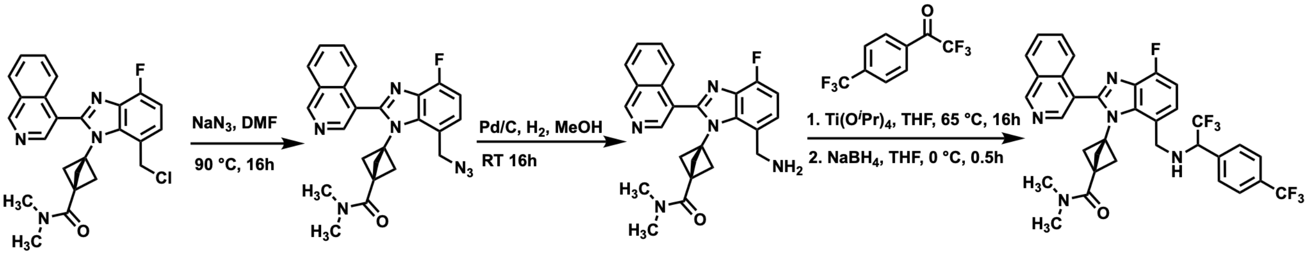


***Scheme 7c. Synthesis of benzimidazole with amide-to-amine attachment of the west side moiety with a benzylic trifluoromethyl group, and benzimidazole fluorination to target the back pocket***

##### 3-(7-(Azidomethyl)-4-fluoro-2-(isoquinolin-4-yl)-1*H*-benzo[*d*]imidazol-1-yl)-*N*,*N*-dimethylbicyclo[1.1.1]pentane-1-carboxamide:

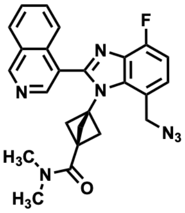

Sodium azide (24.0 mg, 0.370 mmol) was added to a solution of 3-(7-(chloromethyl)-4-fluoro-2-(isoquinolin-4-yl)-1*H*-benzo[*d*]imidazol-1-yl)-*N*,*N*-dimethylbicyclo[1.1.1]pentane-1-carboxamide (55.0 mg, 0.120 mmol) in DMF (0.61 mL). The mixture was heated to 90°C and stirred for 16h. After cooling the reaction was quenched with water (2 mL) and was extracted with DCM (3 X 30 mL). The combined organic phases were washed with brine (30 mL), dried over $Na_2SO_4$ and evaporated under *vacuo* to afford 3-(7-(azidomethyl)-4-fluoro-2-(isoquinolin-4-yl)-1*H*-benzo[*d*]imidazol-1-yl)-*N*,*N*-dimethylbicyclo[1.1.1]pentane-1-carboxamide as a sticky solid which was used in the next step without further purification (45.0 mg, 0.099 mmol, 81%).

**$^{1}H$ NMR (400 MHz, $CDCl_3$):** δ 9.44 (s, 1H), 8.73 (s, 1H), 8.13 (d, *J* = 8.8 Hz, 1H), 7.84 – 7.77 (m, 1H), 7.74 (d, *J* = 7.8 Hz, 2H), 7.30 (dd, *J* = 8.3, 5.0 Hz, 1H), 7.13 (d, *J* = 9.0 Hz, 1H), 4.77 (d, *J* = 3.5 Hz, 2H), 2.96 (s, 3H), 2.82 (s, 3H), 2.45 (dd, *J* = 9.5, 2.3 Hz, 3H), 2.33 (dd, *J* = 9.5, 2.3 Hz, 3H).

**$^{19}F$ NMR (376 MHz, $CDCl_3$):** δ -126.39 (1F).

**LRMS-ESI (*m/z*):** $[M+H]^{+}$ 456.05.

#### 3-(7-(Aminomethyl)-4-fluoro-2-(isoquinolin-4-yl)-1*H*-benzo[*d*]imidazol-1-yl)-*N*,*N*-dimethylbicyclo[1.1.1]pentane-1-carboxamide:

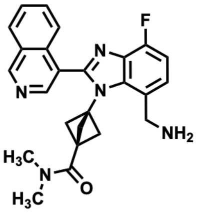


10% Pd over carbon (5 mg) was added to a solution of 3-(7-(azidomethyl)-4-fluoro-2-(isoquinolin-4-yl)-1*H*-benzo[*d*]imidazol-1-yl)-*N*,*N*-dimethylbicyclo[1.1.1]pentane-1-carboxamide (40.0 mg, 0.088 mmol) in MeOH (0.88 mL). The mixture was subjected to three cycles of vacuum followed by hydrogen stream (ballon) and then stirred under $H_2$ atmosphere (1 atm) at room temperature for 16h. The reaction was then diluted with MeOH (5 mL) and filtered over celite. The filtrate was evaporated under vacuum, and the crude was purified by column chromatography (DCM:MeOH) to afford 3-(7-(aminomethyl)-4-fluoro-2-(isoquinolin-4-yl)-1*H*-benzo[*d*]imidazol-1-yl)-*N*,*N*-dimethylbicyclo[1.1.1]pentane-1-carboxamide (19.0 mg, 50%).

**$^{1}H$ NMR (400 MHz, Methanol-$d_4$):** δ 9.50 (s, 1H), 8.73 (s, 1H), 8.30 (d, *J* = 8.2 Hz, 1H), 7.95 – 7.88 (m, 1H), 7.86 – 7.77 (m, 2H), 7.49 (dd, *J* = 8.4, 5.1 Hz, 1H), 7.18 (dd, *J* = 9.5, 8.5 Hz, 1H), 4.45 (d, *J* = 2.6 Hz, 2H), 2.93 (s, 3H), 2.80 (s, 3H), 2.47 (dd, *J* = 9.5, 2.3 Hz, 3H), 2.33 (dd, *J* = 9.5, 2.3 Hz, 3H).

**$^{19}F$ NMR (376 MHz, Methanol-$d_4$):** δ -132.22 (1F).

**LRMS-ESI (*m/z*):** $[M+H]^+$ 430.15.

#### 3-(4-Fluoro-2-(isoquinolin-4-yl)-7-(((2,2,2-trifluoro-1-(4-(trifluoromethyl)phenyl)ethyl)amino)methyl)-1*H*-benzo[*d*]imidazol-1-yl)-*N*,*N*-dimethylbicyclo[1.1.1]pentane-1-carboxamide:

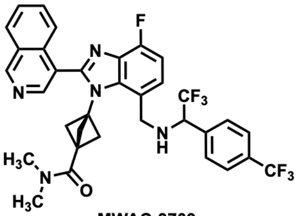


**MWAC-3709**

Titanium tetraisopropoxide (0.026 mL, 0.088 mmol) was added to a solution of 3-(7-(aminomethyl)-4-fluoro-2-(isoquinolin-4-yl)-1*H*-benzo[*d*]imidazol-1-yl)-*N*,*N*-dimethylbicyclo[1.1.1]pentane-1-carboxamide (19.0 mg, 0.044 mmol) and 2,2,2-trifluoro-1-(4-(trifluoromethyl)phenyl)ethan-1-one (13.0 mg, 0.053 mmol) in anhydrous THF (1.1 mL) under $N_2$ atmosphere. The temperature was raised to reflux stirred for 16h. After cooling, the mixture was quenched with water (2 mL) and extracted with EtOAc (3 X 30 mL). The combined organic phases were washed with brine (20 mL), dried over $Na_2SO_4$ and evaporated under *vacuo* to yield crude product, which was purified by column chromatography (DCM:MeOH) affording imine intermediate (11.0 mg, 38%). The intermediate was dissolved in THF (0.84 mL) and cooled to 0°C. Sodium borohydride (1.30 mg, 0.034 mmol) was added and the mixture stirred for 30 min at 0°C, then quenched with 3 drops of saturated aqueous $NH_4Cl$ and evaporated under vacuum. The crude was purified by reverse-phase ($H_2O$:$CH_3CN$) followed by normal-phase chromatography (DCM:MeOH), affording 3-(4-fluoro-2-(isoquinolin-4-yl)-7-(((2,2,2-trifluoro-1-(4-(trifluoromethyl)phenyl)ethyl)amino)methyl)-1H-benzo[d]imidazol-1-yl)-N,N-dimethylbicyclo[1.1.1]pentane-1-carboxamide as a white powder (4.0 mg, 36%).

**$^{1}H$ NMR (400 MHz, DMSO-$d_6$):** *atropisomers observed* δ 9.55 (s, 1H), 8.68 (s, 1H), 8.32 (d, *J* = 7.6 Hz, 1H), 7.93 – 7.76 (m, 4H), 7.65 (t, *J* = 7.7 Hz, 1H), 7.59 – 7.43 (m, 1H), 7.39 – 7.28 (*atro-1,* m, 0.5H), 7.27 – 7.16 (m, 1H), 7.08 – 6.99 (*atro-2*, m, 0.5H), 6.94 – 6.84 (m, 1H), 4.67 – 4.52 (m, 1H), 4.27 – 4.00 (m, 2H), 3.95 – 3.80 (m, 1H), 2.70 (d, *J* = 5.2 Hz, 3H), 2.66 (s, 3H), 2.14 – 2.02 (m, 3H), 2.00 – 1.87 (m, 3H).

**$^{13}C$ NMR (126 MHz, DMSO-$d_6$):** *atropisomers observed* δ 166.1, 166.1, 154.4, 152.4, 152.3, 147.7, 144.6, 131.9, 129.7, 129.7, 129.1, 128.3, 128.2, 127.3, 125.5, 124.0, 123.4, 122.1, 120.9, 120.5, 116.8, 116.2, 56.7, 50.6, 47.9, 36.6, 35.8, 35.3, 31.2, 29.0, 28.6, 26.5, 22.0, 13.9.

**$^{19}F$ NMR (376 MHz, DMSO-$d_6$):** δ -61.24 (3F), -71.90 (3F), -131.21 (3F).

**LRMS-ESI (*m/z*):** $[M+H]^+$ 656.15; $[M+HCOO^-]^-$ 700.30.

#### 11. Addressing Isoquinoline (West Side) Metabolism on MWAC-3424:

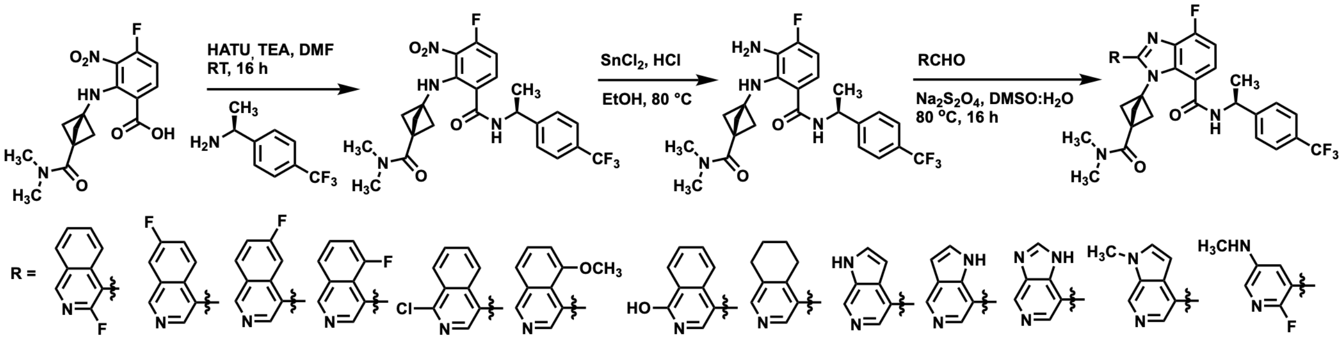


***Scheme 8a. Synthesis of different benzimidazole analogues with fluorine targeting of the back pocket***

##### (*S*)-3-((2-Amino-3-fluoro-6-((1-(4-(trifluoromethyl)phenyl)ethyl)carbamoyl)phenyl)amino)-*N*,*N*-dimethylbicyclo[1.1.1]pentane-1-carboxamide:

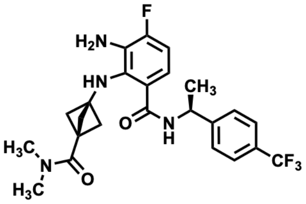

**Synthesized using General Experimental Procedure for Reduction of Nitro to Amine using $SnCl_2$,** brown powder (356 mg, 95%).

**$^1H$ NMR (400 MHz, $CDCl_3$):** δ 7.61 (d, *J* = 8.2 Hz, 2H), 7.49 (d, *J* = 8.2 Hz, 2H), 6.86 (dd, *J* = 8.6, 5.9 Hz, 1H), 6.81 – 6.76 (m, 2H), 5.62 (s, 1H), 5.32 – 5.20 (m, 1H), 4.02 (s, 2H), 2.94 (s, 3H), 2.89 (s, 3H), 2.03 (s, 6H), 1.59 (d, *J* = 7.0 Hz, 3H).

**$^{19}F$ NMR (376 MHz, $CDCl_3$):** δ -62.51 (3F), -127.89 (1F).

**LRMS-ESI (*m/z*):** $[M+H]^+$ 479.15; $[M-H]^-$ 477.15.

##### 3-Fluoroisoquinoline-4-carbaldehyde:

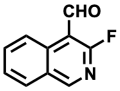

**Synthesized using General Experimental Procedure for Formylation** (31.0 mg, 80%).

**$^1H$ NMR (400 MHz, $CDCl_3$):** δ 10.73 (s, 1H), 9.26 (d, *J* = 8.7 Hz, 1H), 9.16 (s, 1H), 8.05 (d, *J* = 8.3 Hz, 1H), 7.96 – 7.87 (m, 1H), 7.67 (dd, *J* = 8.0, 7.0 Hz, 2H).

**LRMS-ESI (*m/z*):** $[(M-Boc)+H]^+$ 175.95.

**(*S*)-1-(3-(Dimethylcarbamoyl)bicyclo[1.1.1]pentan-1-yl)-4-fluoro-2-(3-fluoroisoquinolin-4-yl)-*N*-(1-(4-(trifluoromethyl)phenyl)ethyl)-1*H*-benzo[*d*]imidazole-7-carboxamide:**

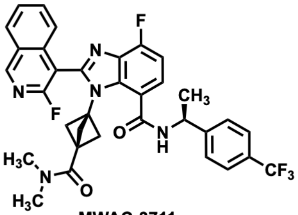


MWAC-3711

**Synthesized using General Experimental Procedure for Cyclization to form Benzimidazole using Acidic Condition (G),** white powder (11.0 mg, 24%).

**$^{1}H$ NMR (400 MHz, DMSO-$d_6$):** δ 9.53 (dd, $J$ = 8.0, 2.7 Hz, 1H), 9.43 (d, $J$ = 1.5 Hz, 1H), 8.38 (d, $J$ = 8.2 Hz, 1H), 7.95 – 7.86 (m, 1H), 7.83 – 7.76 (m, 1H), 7.74 – 7.66 (m, 4H), 7.64 – 7.58 (m, 1H), 7.49 (dd, $J$ = 8.3, 5.1 Hz, 1H), 7.37 – 7.26 (m, 1H), 5.22 (app p, $J$ = 7.1 Hz, 1H), 2.67 (*atro-1*, s, 1.5H), 2.64 (*atro-2*, s, 1.5H), 2.62 (*atro-1*, s, 1.5H), 2.60 (*atro-2*, s, 1.5H), 2.18 – 2.07 (m, 6H), 1.52 (d, $J$ = 7.0 Hz, 3H).

**$^{19}F$ NMR (376 MHz, DMSO-$d_6$):** δ -60.81 (3F), -73.08 (1F), -125.55 (1F)

**$^{13}C$ NMR (126 MHz, DMSO-$d_6$):** δ 167.0, 166.0, 159.3, 156.9, 155.3, 154.6, 152.7, 149.1, 147.1, 138.0, 134.4, 133.3, 132.6, 128.7, 127.7, 127.5, 126.9, 126.7, 125.6, 125.3, 123.8, 122.9, 120.3, 107.8, 106.0, 55.2, 50.5, 48.6, 36.5, 36.4, 35.3, 35.2, 22.6, 22.4.

**LRMS-ESI (*m/z*):** $[M+H]^+$ 634.20.

**7-Fluoroisoquinoline-4-carbaldehyde:**

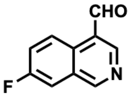


**Synthesized using General Experimental Procedure for Formylation,** white powder (10.0 mg, 43%).

**$^{1}H$ NMR (400 MHz, $CDCl_3$):** δ 10.36 (s, 1H), 9.39 (s, 1H), 9.33 – 9.21 (m, 2H), 8.92 (s, 1H), 7.75 – 7.63 (m, 2H).

**$^{19}F$ NMR (376 MHz, $CDCl_3$):** δ -108.98 (1F).

**LRMS-ESI (*m/z*):** $[M+H]^+$ 175.95.

**(*S*)-1-(3-(Dimethylcarbamoyl)bicyclo[1.1.1]pentan-1-yl)-4-fluoro-2-(7-fluoroisoquinolin-4-yl)-*N*-(1-(4-(trifluoromethyl)phenyl)ethyl)-1*H*-benzo[*d*]imidazole-7-carboxamide:**

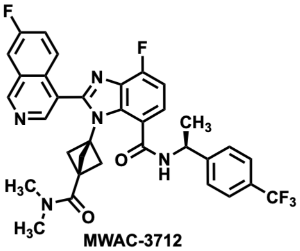


MWAC-3712

**Synthesized using General Experimental Procedure for Cyclization to form Benzimidazole using Acidic Condition (G),** white powder (22.0 mg, 42%).

**$^{1}H$ NMR (400 MHz, DMSO-$d_6$):** δ 9.56 (s, 1H), 9.50 (d, $J$ = 7.9 Hz, 1H), 8.71 (s, 1H), 8.15 (dd, $J$ = 9.0, 1.6 Hz, 2H), 7.82 (d, $J$ = 6.0 Hz, 2H), 7.70 (app q, $J$ = 8.5 Hz, 4H), 7.54 – 7.46 (m, 1H), 7.29 (dd, $J$ = 9.8, 8.4 Hz, 1H), 5.29 – 5.17 (m, 1H), 2.67 – 2.55 (m, 6H), 2.14 – 2.00 (m, 6H), 1.52 (d, $J$ = 7.1 Hz, 3H).

**$^{13}C$ NMR (126 MHz, DMSO-$d_6$):** δ 166.9, 166.1, 162.0, 161.7, 159.2, 154.1, 154.0, 152.8, 149.1, 144.2, 144.2, 132.6, 132.5, 131.3, 126.9, 125.3, 125.3, 122.8, 122.8, 122.6, 120.2, 111.6, 107.7, 55.4, 50.9, 48.6, 48.6, 36.4, 36.4, 36.4, 36.0, 35.2, 22.5, 22.4.

**$^{19}F$ NMR (376 MHz, DMSO-$d_6$):** δ -60.80 (3F), -110.19 (1F), -125.50 (1F)

**LRMS-ESI (*m/z*):** $[M+H]^+$ 634.20.

##### (*S*)-1-(3-(Dimethylcarbamoyl)bicyclo[1.1.1]pentan-1-yl)-4-fluoro-2-(6-fluoroisoquinolin-4-yl)-*N*-(1-(4-(trifluoromethyl)phenyl)ethyl)-1*H*-benzo[*d*]imidazole-7-carboxamide:

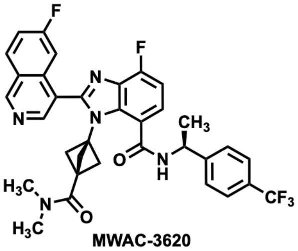


MWAC-3620

**Synthesized using General Experimental Procedure for Cyclization to form Benzimidazole using Acidic Condition (G),** white powder (26.0 mg, 44%).

**$^1H$ NMR (400 MHz, DMSO-$d_6$):** *atropisomers observed* δ 9.60 (s, 1H), 9.49 (d, *J* = 7.9 Hz, 1H), 8.75 (s, 1H), 8.47 (dd, *J* = 9.0, 5.7 Hz, 1H), 7.81 – 7.65 (m, 5H), 7.50 (t, *J* = 9.2 Hz, 2H), 7.33 – 7.24 (m, 1H), 5.23 (q, *J* = 7.3 Hz, 1H), 2.65 (d, *J* = 13.7 Hz, 2H), 2.60 (d, *J* = 11.2 Hz, 2H), 2.21 – 1.98 (m, 6H), 1.52 (d, *J* = 7.0 Hz, 3H).

**$^{13}C$ NMR (126 MHz, DMSO-$d_6$):** *atropisomers observed* δ 166.9, 166.1, 164.8, 162.3, 155.4, 154.3, 152.9, 152.1, 149.1, 145.4, 135.4, 132.5, 132.3, 127.6, 127.3, 126.9, 125.6, 125.3, 124.9, 122.9, 120.3, 118.9, 112.8, 108.1, 107.7, 55.4, 50.9, 48.6, 36.4, 36.4, 36.0, 35.2, 22.6, 22.3.

**$^{19}F$ NMR (376 MHz, DMSO-$d_6$):** δ -60.81 (3F), -103.93 (1F), -125.92 (1F).

**LRMS-ESI (*m/z*):** $[M+H]^+$ 634.20; $[M-H]^-$ 632.15.

##### 5-Fluoroisoquinoline-4-carbaldehyde:

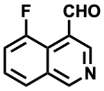


**Synthesized using General Experimental Procedure for Formylation,** light orange powder (31.0 mg, 62%).

**$^1H$ NMR (400 MHz, $CDCl_3$):** δ 11.02 (d, *J* = 2.9 Hz, 1H), 9.46 (d, *J* = 2.0 Hz, 1H), 9.14 (s, 1H), 7.94 (d, *J* = 8.0 Hz, 1H), 7.74 – 7.66 (m, 1H), 7.65 – 7.53 (m, 1H).

**$^{19}F$ NMR (376 MHz, $CDCl_3$):** δ -108.08 (1F).

**LRMS-ESI (*m/z*):** $[M+H]^+$ 175.95.

##### (*S*)-1-(3-(Dimethylcarbamoyl)bicyclo[1.1.1]pentan-1-yl)-4-fluoro-2-(5-fluoroisoquinolin-4-yl)-*N*-(1-(4-(trifluoromethyl)phenyl)ethyl)-1*H*-benzo[*d*]imidazole-7-carboxamide:

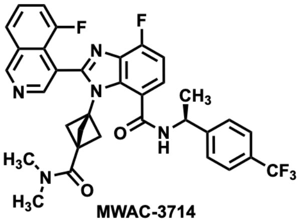


MWAC-3714

**Synthesized using General Experimental Procedure for Cyclization to form Benzimidazole using Acidic Condition (G),** white powder (24.0 mg, 60%).

**$^1H$ NMR (400 MHz, DMSO-$d_6$):** δ 9.65 (t, *J* = 2.2 Hz, 1H), 9.52 (t, *J* = 8.5 Hz, 1H), 8.71 (s, 1H), 8.21 (dd, *J* = 8.2, 1.8 Hz, 1H), 7.90 – 7.78 (m, 1H), 7.77 – 7.60 (m, 5H), 7.42 (dd, *J* = 8.2, 5.1 Hz, 1H), 7.30 – 7.18 (m, 1H), 5.31 – 5.12 (m, 1H), 2.65 (*atro-1*, s, 1.5H), 2.62 (*atro-2*, s, 1.5H), 2.60 (*atro-1*, s, 1.5H), 2.59 (*atro-2*, s, 1.5H), 2.16 – 2.01 (m, 6H), 1.51 (dd, *J* = 7.0, 3.6 Hz, 3H).

**$^{13}C$ NMR (126 MHz, DMSO-$d_6$):** δ 167.3, 166.2, 157.3, 155.1, 154.8, 154.5, 152.6, 152.5, 149.2, 145.5, 133.9, 132.0, 129.0, 128.6, 127.7, 127.4, 126.9, 125.6, 125.3, 125.0, 124.7, 124.5, 122.9, 120.1, 118.7, 116.9, 107.3, 55.5, 50.5, 48.5, 36.0, 35.2, 22.6, 22.5.

**$^{19}F$ NMR (376 MHz, DMSO-$d_6$):** δ -60.80 (3F), -116.98 (1F), -126.21 (1F)

**LRMS-ESI (*m/z*):** $[M+H]^+$ 634.25; $[M-H]^-$ 632.20.

##### ((*S*)-2-(1-Chloroisoquinolin-4-yl)-1-(3-(dimethylcarbamoyl)bicyclo[1.1.1]pentan-1-yl)-4-fluoro-*N*-(1-(4-(trifluoromethyl)phenyl)ethyl)-1*H*-benzo[*d*]imidazole-7-carboxamide:

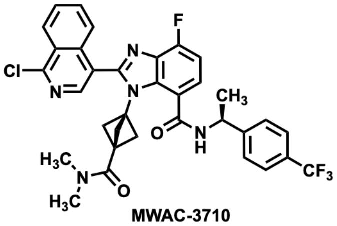


MWAC-3710

**Synthesized using General Experimental Procedure for Cyclization to form Benzimidazole using Acidic Condition (G),** white powder (8.0 mg, 20%).

**$^1H$ NMR (400 MHz, DMSO-$d_6$):** δ 9.53 (d, *J* = 8.0 Hz, 1H), 8.57 (s, 1H), 8.51 – 8.46 (m, 1H), 8.08 – 7.92 (m, 2H), 7.79 – 7.66 (m, 5H), 7.51 (dd, *J* = 6.9, 4.3 Hz, 1H), 7.31 (dd, *J* = 9.7, 8.5 Hz, 1H), 5.23 (app p, *J* = 7.0 Hz, 1H), 2.63 (s, 6H), 2.17 – 2.02 (m, 6H), 1.53 (d, *J* = 7.0 Hz, 3H).

**$^{13}C$ NMR (126 MHz, DMSO-$d_6$):** δ 167.4, 166.6, 155.8, 153.3, 153.0, 151.8, 149.6, 143.8, 136.8, 135.5, 133.6, 133.0, 130.6, 130.3, 129.8, 128.1, 127.8, 127.4, 126.8, 125.8, 125.8, 125.6, 124.2, 123.4, 120.7, 108.4, 108.2, 55.9, 51.3, 49.1, 36.9, 36.4, 35.7, 23.0.

**$^{19}F$ NMR (376 MHz, DMSO-$d_6$):** δ -60.80 (3F), -125.47(1F).

**LRMS-ESI (*m/z*):** $[M+H]^+$ 650.15; $[M-H]^-$ 648.10.

##### 5-Methoxyisoquinoline-4-carbaldehyde:

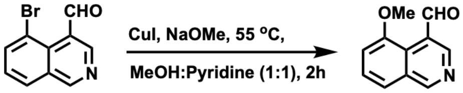


A freshly prepared 10% methanolic solution of sodium methoxide (0.730 mL, 1.30 mmol ) was added dropwise to a solution of 5-bromoisoquinoline-4-carbaldehyde (50.0 mg, 0.210 mmol) and copper iodide (20.0 mg, 0.110 mmol) in a 1:1 mixture of MeOH and pyridine (2.8 mL). The mixture was heated to 55°C and stirred for 2h. After cooling the reaction was quenched with a 10% aqueous ammonia (2 mL) and extracted with EtOAc (3 X 30 mL). The combined organic layers were combined, dried over $Na_2SO_4$ and evaporated under vacuo. The obtained crude product was purified by column chromatography (Hex:EtOAc) to afforded 5-methoxyisoquinoline-4-carbaldehyde as a sticky solid (24.0 mg, 61%).

**$^1H$ NMR (400 MHz, $CDCl_3$):** δ 10.92 (s, 1H), 9.12 (s, 1H), 8.68 (s, 1H), 7.48 – 7.36 (m, 2H), 6.98 (d, *J* = 7.5 Hz, 1H), 3.84 (s, 3H).

**LRMS-ESI (*m/z*):** $[M+H]^+$ 188.15.

#### (*S*)-1-(3-(Dimethylcarbamoyl)bicyclo[1.1.1]pentan-1-yl)-4-fluoro-2-(5-methoxyisoquinolin-4-yl)-*N*-(1-(4-(trifluoromethyl)phenyl)ethyl)-1*H*-benzo[*d*]imidazole-7-carboxamide:

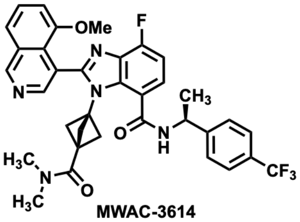


**MWAC-3614**

**Synthesized using General Experimental Procedure for Cyclization to form Benzimidazole using Acidic Condition (G),** white powder (13.0 mg, 32%).

**$^{1}$H NMR (400 MHz, DMSO-$d_6$):** *atropisomers observed* δ 9.54 – 9.46 (m, 2H), 8.53 (d, *J* = 6.4 Hz, 1H), 7.86 (dd, *J* = 7.7, 4.8 Hz, 1H), 7.77 – 7.66 (m, 5H), 7.44 – 7.33 (m, 1H), 7.28 (d, *J* = 7.9 Hz, 1H), 7.25 – 7.16 (m, 1H), 5.30 – 5.12 (m, 1H), 3.55 (*atro-1*, s, 1.5H), 3.53 (*atro-2*, s, 1.5H), 2.73 (*atro-1*, s, 1.5H), 2.64 (*atro-2*, s, 1.5H), 2.57 (*atro-1*, s, 1.5H), 2.51 (*atro-2*, s, 1.5H), 2.10 – 2.06 (*atro-1*, m, 3H), 2.04 – 1.93 (*atro-2*, m, 3H), 1.51 (t, *J* = 7.1 Hz, 3H).

**$^{19}$F NMR (376 MHz, DMSO-$d_6$):** δ -60.78 (3F), -126.53 (1F).

**LRMS-ESI (*m/z*):** $[M+H]^{+}$ 646.30; $[M-H]^{-}$ 644.15.

#### (*S*)-1-(3-(Dimethylcarbamoyl)bicyclo[1.1.1]pentan-1-yl)-4-fluoro-2-(1-hydroxyisoquinolin-4-yl)-*N*-(1-(4-(trifluoromethyl)phenyl)ethyl)-1*H*-benzo[*d*]imidazole-7-carboxamide:

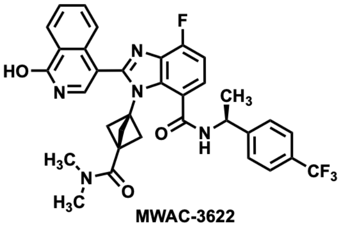


**MWAC-3622**

**Synthesized using General Experimental Procedure for Cyclization to form Benzimidazole using Acidic Condition (G),** white powder (22.0 mg, 56%).

**$^{1}$H NMR (400 MHz, DMSO-$d_6$):** δ 11.78 (s, 1H), 9.45 (d, *J* = 7.9 Hz, 1H), 8.32 (dd, *J* = 8.0, 1.4 Hz, 1H), 7.79 – 7.65 (m, 5H), 7.60 (dd, *J* = 8.1, 7.1 Hz, 1H), 7.52 (d, *J* = 5.0 Hz, 1H), 7.44 (dd, *J* = 8.4, 5.0 Hz, 1H), 7.33 (t, *J* = 7.7 Hz, 1H), 7.24 (dd, *J* = 9.9, 8.3 Hz, 1H), 5.21 (p, *J* = 7.2 Hz, 1H), 2.72 – 2.62 (m, 6H), 2.30 – 2.13 (m, 6H), 1.51 (d, *J* = 7.1 Hz, 3H).

**$^{13}$C NMR (101 MHz, DMSO-$d_6$):** δ 165.4, 164.7, 159.7, 147.5, 134.9, 131.3, 130.9, 130.8, 130.7, 125.7, 125.6, 125.3, 124.0, 123.7, 123.6, 123.6, 123.5, 122.9, 122.6, 121.3, 118.5, 105.9, 105.7, 53.8, 49.3, 46.9, 34.8, 34.4, 33.6, 20.8.

**$^{19}$F NMR (376 MHz, DMSO-$d_6$):** δ -60.80 (3F), -125.74 (1F).

**LRMS-ESI (*m/z*):** $[M+H]^{+}$ 632.20; $[M-H]^{-}$ 630.15.

#### 5,6,7,8-Tetrahydroisoquinoline-4-carbaldehyde:

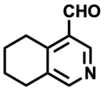


**Synthesized using General Experimental Procedure for Formylation,** sticky solid (39.0 mg, 99%).

$^{1}$H NMR (400 MHz, $CDCl_3$) δ 10.24 (s, 1H), 8.73 (s, 1H), 8.50 – 8.42 (m, 1H), 3.19 (t, *J* = 5.5 Hz, 2H), 2.91 – 2.79 (m, 2H), 1.91 – 1.77 (m, 4H).

**(*S*)-1-(3-(Dimethylcarbamoyl)bicyclo[1.1.1]pentan-1-yl)-4-fluoro-2-(5,6,7,8-tetrahydroisoquinolin-4-yl)-*N*-(1-(4-(trifluoromethyl)phenyl)ethyl)-1*H*-benzo[*d*]imidazole-7-carboxamide:**

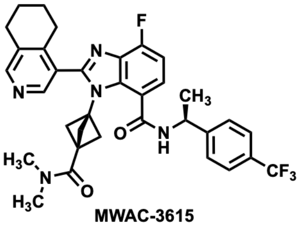


**MWAC-3615**

**Synthesized using General Experimental Procedure for Cyclization to form Benzimidazole using Acidic Condition (G),** white powder (17.0 mg, 44%).

**$^1$H NMR (400 MHz, DMSO-$d_6$**): δ 9.46 (dd, *J* = 7.9, 3.9 Hz, 1H), 8.49 (s, 1H), 8.38 – 8.33 (m, 1H), 7.76 – 7.64 (m, 4H), 7.46 – 7.36 (m, 1H), 7.30 – 7.18 (m, 1H), 5.27 – 5.15 (m, 1H), 2.84 (app t, *J* = 8.4 Hz, 2H), 2.76 – 2.66 (m, 6H), 2.64 – 2.60 (m, 1H), 2.44 – 2.34 (m, 1H), 2.27 – 2.17 (m, 6H), 1.83 – 1.64 (m, 4H), 1.51 (d, *J* = 6.7 Hz, 3H).

**$^{13}$C NMR (126 MHz, DMSO-$d_6$):** δ 167.1, 166.3, 152.7, 151.5, 149.1, 147.4, 145.4, 134.4, 133.0, 132.4, 132.3, 127.2, 126.9, 125.6, 125.3, 124.5, 122.9, 120.1, 120.1, 107.4, 55.6, 50.6, 48.6, 48.5, 36.5, 36.5, 36.0, 35.2, 26.0, 25.7, 22.5, 22.4, 21.6, 21.5.

**$^{19}$F NMR (376 MHz, DMSO-$d_6$):** δ -60.80 (3F), -125.92 (1F).

**LRMS-ESI (*m/z*):** $[M+H]^+$ 620.25; $[M-H]^-$ 618.20.

**1*H*-Pyrrolo[3,2-c]pyridine-7-carbaldehyde:**

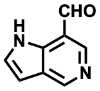


**Synthesized using General Experimental Procedure for Formylation,** sticky solid (27.0 mg, 18%).

**$^1$H NMR (400 MHz, $CDCl_3$):** δ 10.22 (s, 1H), 10.14 (s, 1H), 9.13 (s, 1H), 8.77 (s, 1H), 7.39 (dd, *J* = 3.2, 2.2 Hz, 1H), 6.75 (dd, *J* = 3.2, 2.1 Hz, 1H).

**LRMS-ESI (*m/z*):** $[M+H]^+$ 146.90.

**(*S*)-1-(3-(Dimethylcarbamoyl)bicyclo[1.1.1]pentan-1-yl)-4-fluoro-2-(1*H*-pyrrolo[3,2-c]pyridin-7-yl)-*N*-(1-(4-(trifluoromethyl)phenyl)ethyl)-1*H*-benzo[*d*]imidazole-7-carboxamide:**

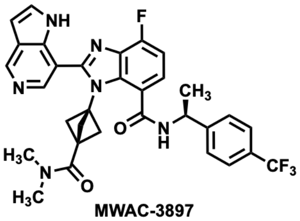


**MWAC-3897**

**Synthesized using General Experimental Procedure for Cyclization to form Benzimidazole using Acidic Condition (G),** white powder (12.0 mg, 24%).

**$^1$H NMR (400 MHz, DMSO-$d_6$):** δ 11.70 (s, 1H), 9.44 (d, *J* = 8.0 Hz, 1H), 9.01 (s, 1H), 8.29 (s, 1H), 7.83 – 7.65 (m, 4H), 7.52 (dd, *J* = 3.2, 2.3 Hz, 1H), 7.46 (dd, *J* = 8.4, 5.1 Hz, 1H), 7.25 (dd, *J* = 9.9, 8.3 Hz, 1H), 6.74 (dd, *J* = 3.2, 1.7 Hz, 1H), 5.29 – 5.18 (m, 1H), 2.65 (s, 6H), 2.12 (s, 6H), 1.52 (d, *J* = 7.1 Hz, 3H).

**$^{19}$F NMR (376 MHz, DMSO-$d_6$):** δ -60.79 (3F), -125.51 (1F).

**LRMS-ESI (*m/z*):** $[M+H]^+$ 605.20; $[M-H]^-$ 603.15.

**Ethyl 3-(4-methoxybenzyl)-3*H*-imidazo[4,5-c]pyridine-7-carboxylate** and **ethyl 1-(4-methoxybenzyl)-1*H*-imidazo[4,5-c]pyridine-7-carboxylate:**

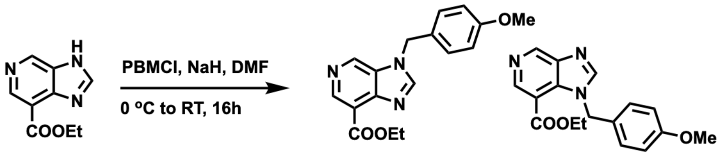


A solution of ethyl 3*H*-imidazo[4,5-c]pyridine-7-carboxylate (300 mg, 11.57 mmol) in anhydrous DMF (6.28 mL) was added to an ice-cold suspension of sodium hydride (88.0 mg, 2.20 mmol, 60% suspension in mineral oil) in anhydrous DMF (1 mL) under argon atmosphere. The mixture was stirred for 15 min at 0°C , then for 15 min at room temperature and finally cooled again to 0°C. A solution of 1-chloromethyl-4-methoxy-benzene (442 mg, 2.82 mmol) in anhydrous DMF (0.5 mL) was added. The mixture was stirred at room temperature for 16 h. The reaction was quenched with water (5 mL) and extracted with EtOAc (3 X 50 mL). The combined organic layers were washed with brine (3 X 50 mL) and dried over $Na_2SO_4$ and evaporated under *vacuo*. The obtained crude was purified by column chromatography (DCM:MeOH) to afforded ethyl 3-(4-methoxybenzyl)-3*H*-imidazo[4,5-c]pyridine-7-carboxylate (302 mg, 62%) as a dark yellow oil. The product was obtained as a 1:1 mixture of regioisomers (PMB on N1 and N3)

**$^1H$ NMR (400 MHz, $CDCl_3$):** *regioisomer 1* δ 9.19 (s, 1H), 8.86 (s, 1H), 8.16 (s, 1H), 7.12 (d, *J* = 8.7 Hz, 2H), 6.90 – 6.81 (d, *J* = 8.7 Hz, 2H), 5.71 (s, 2H), 4.50 (q, *J* = 7.1 Hz, 2H), 3.75 (s, 3H), 1.43 (t, *J* = 7.1 Hz, 3H).

**$^1H$ NMR (400 MHz, $CDCl_3$):** *regioisomer 2* δ 9.02 (s, 1H), 8.80 (s, 1H), 7.99 (s, 1H), 6.94 (d, *J* = 8.7 Hz, 2H), 6.85 – 6.74 (d, *J* = 8.7 Hz, 2H), 5.37 (s, 2H), 4.33 (q, *J* = 7.1 Hz, 2H), 3.72 (s, 3H), 1.31 (t, *J* = 7.1 Hz, 3H).

**LRMS-ESI (*m/z*):** $[M+H]^+$ 312.2.

**Ethyl 3-(4-methoxybenzyl)-3*H*-imidazo[4,5-c]pyridine-7-carboxylate** and **ethyl 1-(4-methoxybenzyl)-1*H*-imidazo[4,5-c]pyridine-7-carboxylate:**

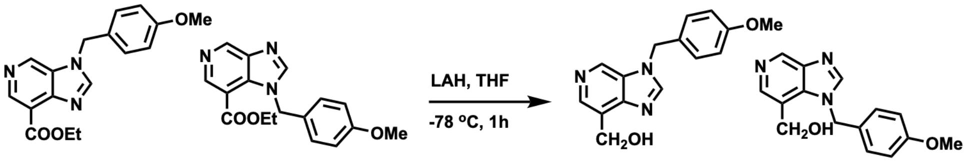


A 2M solution of lithium aluminum hydride in THF (0.250 mL, 0.500 mmol) was added to a solution of ethyl 3-(4-methoxybenzyl)-3*H*-imidazo[4,5-c]pyridine-7-carboxylate (130 mg, 0.418 mmol) (mix of regioisomers) in THF (2.78 mL) at -78°C. The mixture was stirred for 1h at -78°C. The reaction was quenched with a saturated aqueous solution of the Rochelle’s salt and diluted with EtOAc (50 mL). The mixture was stirred at room temperature for 2h. The layers were separated and the aqueous layer was extracted with EtOAc (3 X 50 mL). The combined organic layers were washed with water (50 mL) and brine (50 mL), dried over $Na_2SO_4$ and evaporated under *vacuo*. The obtained crude was purified by column chromatography (DCM:MeOH) to afford two separated regioisomers (3-(4-methoxybenzyl)-3*H*-

imidazo[4,5-c]pyridin-7-yl)methanol (12.0 mg, 11%) and (1-(4-methoxybenzyl)-1*H*-imidazo[4,5-c]pyridin-7-yl)methanol (13.0 mg, 12%).

*ethyl 3-(4-methoxybenzyl)-3H-imidazo[4,5-c]pyridine-7-carboxylate (F1)*

**$^1$H NMR (400 MHz, $CDCl_3$):** δ 8.66 (s, 1H), 8.38 (s, 1H), 8.01 (s, 1H), 7.17 (d, *J* = 8.7 Hz, 2H), 6.89 (d, *J* = 8.7 Hz, 2H), 5.36 (s, 2H), 5.12 (s, 2H), 3.79 (s, 3H).

*ethyl 1-(4-methoxybenzyl)-1H-imidazo[4,5-c]pyridine-7-carboxylate (F2)*

**$^1$H NMR (400 MHz, $CDCl_3$):** δ 8.96 (s, 1H), 7.96 (s, 1H), 7.88 (s, 1H), 7.00 (d, *J* = 8.7 Hz, 2H), 6.85 (d, *J* = 8.7 Hz, 2H), 5.67 (s, 2H), 4.66 (s, 2H), 3.77 (s, 3H).

**LRMS-ESI (*m/z*):** $[M+H]^+$ 270.8.

**3-(4-Methoxybenzyl)-3*H*-imidazo[4,5-c]pyridine-7-carbaldehyde** and **1-(4-methoxybenzyl)-1*H*-imidazo[4,5-c]pyridine-7-carbaldehyde:**

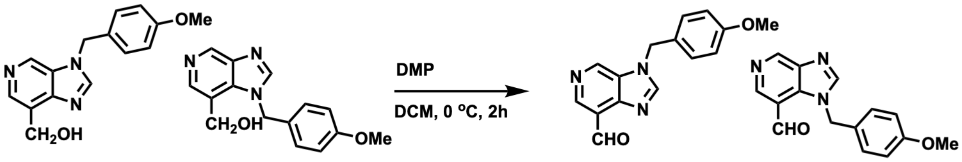


Dess-Martin periodinane (82.0 mg, 0.194 mmol) was added an ice-cold solution of ethyl 3-(4-methoxybenzyl)-3*H*-imidazo[4,5-c]pyridine-7-carboxylate and ethyl 1-(4-methoxybenzyl)-1*H*-imidazo[4,5-c]pyridine-7-carboxylate (40.0 mg, 0.148 mmol) in DCM (1.5 mL). The reaction mixture was stirred at 0°C for 1h then evaporated under *vacuo*. The obtained crude was purified by column chromatography (DCM:MeOH) to afforded 3-(4-methoxybenzyl)-3*H*-imidazo[4,5-c]pyridine-7-carbaldehyde and 1-(4-methoxybenzyl)-1*H*-imidazo[4,5-c]pyridine-7-carbaldehyde as a 1:1 mixture (32.0 mg, 81%).

**$^1$H NMR (400 MHz, $CDCl_3$):** *regioisomer 1* δ 10.70 (s, 1H), 9.26 (s, 1H), 8.87 (s, 1H), 8.20 (s, 1H), 7.18 (d, *J* = 8.7 Hz, 2H), 6.89 (d, *J* = 8.7 Hz, 2H), 5.90 (s, 2H), 3.78 (s, 3H).

**$^1$H NMR (400 MHz, $CDCl_3$):** *regioisomer 2* δ 10.06 (s, 1H), 8.90 (s, 1H), 8.82 (s, 1H), 8.04 (s, 1H), 7.02 (d, *J* = 8.7 Hz, 2H), 6.81 (d, *J* = 8.7 Hz, 2H), 5.42 (s, 2H), 3.74 (s, 3H).

**LRMS-ESI (*m/z*):** $[M+H]^+$ 268.1.

**(*S*)-1-(3-(Dimethylcarbamoyl)bicyclo[1.1.1]pentan-1-yl)-4-fluoro-2-(3*H*-imidazo[4,5-c]pyridin-7-yl)-*N*-(1-(4-(trifluoromethyl)phenyl)ethyl)-1*H*-benzo[*d*]imidazole-7-carboxamide:**

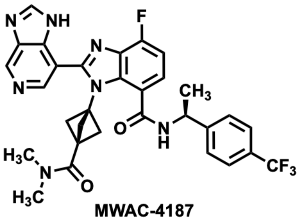


MWAC-4187

**Synthesized using General Experimental Procedure for Cyclization to form Benzimidazole using Acidic Condition (G)** Followed by Deprotection of PMB using TFA, white powder (14.0 mg, 88%).

**$^1$H NMR (400 MHz, DMSO-$d_6$):** δ 13.25 (s, 1H), 9.49 (d, *J* = 7.9 Hz, 1H), 9.12 (s, 1H), 8.51 (d, *J* = 10.6 Hz, 2H), 7.76 – 7.66 (m, 4H), 7.50 – 7.43 (m, 1H), 7.26 (t, *J* = 9.1 Hz, 1H), 5.28 – 5.20 (m, 1H), 2.68 – 2.62 (m, 6H), 2.27 – 1.99 (m, 6H), 1.52 (d, *J* = 7.0 Hz, 3H).

**$^{19}$F NMR (376 MHz, DMSO-$d_6$):** δ -60.79 (3F); -125.72 (1F).

**LRMS-ESI (*m/z*):** $[M+H]^+$ 650.2; $[M-H]^-$ 648.2.

**1-Methyl-1*H*-pyrrolo[2,3-c]pyridine-4-carbaldehyde:**

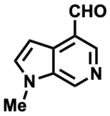


**Synthesized using General Experimental Procedure for Formylation,** sticky solid (70.0 mg, 92%).

**$^1$H NMR (400 MHz, $CDCl_3$):** δ 10.29 (s, 1H), 8.93 (s, 1H), 8.71 (s, 1H), 7.40 (d, *J* = 2.9 Hz, 1H), 7.23 (d, *J* = 2.9 Hz, 1H), 3.99 (s, 3H).

**LRMS-ESI (*m/z*):** $[M+H]^+$ 161.20.

**(*S*)-1-(3-(Dimethylcarbamoyl)bicyclo[1.1.1]pentan-1-yl)-4-fluoro-2-(1-methyl-1*H*-pyrrolo[2,3-c]pyridin-4-yl)-*N*-(1-(4-(trifluoromethyl)phenyl)ethyl)-1*H*-benzo[*d*]imidazole-7-carboxamide:**

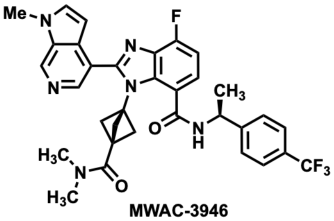


MWAC-3946

**Synthesized using General Experimental Procedure for Cyclization to form Benzimidazole using Acidic Condition (G),** white powder (10.0 mg, 19%).

**$^1$H NMR (400 MHz, DMSO-$d_6$):** δ 9.47 (d, *J* = 7.9 Hz, 1H), 9.04 (s, 1H), 8.34 (s, 1H), 7.76 – 7.63 (m, 5H), 7.47 (dd, *J* = 8.4, 5.0 Hz, 1H), 7.24 (dd, *J* = 9.9, 8.4 Hz, 1H), 6.43 (d, *J* = 2.8 Hz, 1H), 5.28 – 5.17 (m, 1H), 4.01 (s, 3H), 2.65 (s, 3H), 2.64 (s, 3H), 2.18 – 2.05 (m, 6H), 1.52 (d, *J* = 7.1 Hz, 3H).

**$^{13}$C NMR (126 MHz, DMSO-$d_6$):** δ 167.4, 166.8, 155.1, 153.3, 149.7, 139.7, 136.4, 136.3, 135.6, 135.2, 133.3, 133.1, 132.6, 128.1, 127.4, 126.1, 125.8, 125.0, 123.3, 120.6, 119.0, 108.2, 108.0, 99.7, 55.8, 51.7, 49.0, 40.6, 36.9, 36.3, 35.7, 33.5, 22.9.

**$^{19}$F NMR (376 MHz, DMSO-$d_6$):** δ -60.79 (3F), -125.50 (1F).

**LRMS-ESI (*m/z*):** $[M+H]^+$ 619.20; $[M-H]^-$ 617.40.

##### ***tert*-Butyl (5-bromo-6-fluoropyridin-3-yl)carbamate:**

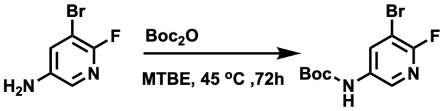


Di-*tert*-butyldicarbonate (4.57 g, 20.9 mmol) was added to a solution of 5-bromo-6-fluoropyridin-3-amine (1.00 g, 5.24 mmol) in methyl tert-butyl ether (MTBE) (2.62 mL). The mixture was heated to 45°C and stirred for 72h, then evaporated under *vacuo*. The obtained crude was purified by column chromatography (Hex:EtOAc) to afford tert-butyl (5-bromo-6-fluoropyridin-3-yl)carbamate (1.30 g, 85%) as a light brown solid.

**$^{1}H$ NMR (400 MHz, $CDCl_3$):** δ 8.36 (s, 1H), 7.94 (dd, $J$ = 2.5, 1.7 Hz, 1H), 6.78 (s, 1H), 1.51 (s, 9H).

**$^{19}F$ NMR (376 MHz, $CDCl_3$):** δ -72.77 (1F)

##### ***tert*-Butyl (5-bromo-6-fluoropyridin-3-yl)(methyl)carbamate:**

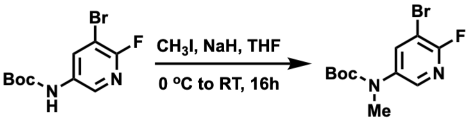


A 60% dispersion of sodium hydride in mineral oil (54.0 mg, 1.34 mmol) was dissolved in anhydrous THF (10.3 mL) and stirred at room temperature for 30 minutes under nitrogen atmosphere. The mixture was cooled at 0°C and tert-butyl (5-bromo-6-fluoropyridin-3-yl)carbamate (300 mg, 1.03 mmol) was added. The mixture was stirred at 0°C for 30 min before the addition of methyl iodide (0.087 mL, 1.30 eq, 1.34 mmol). The flask was warmed to room temperature and stirred for 16h. The reaction was quenched with water (2 mL) and extracted with EtOAc (3 X 50 mL). The combined organic layers were washed with sat. $NH_4Cl$ (50 mL), water (50 mL) and brine (50 mL). The organic layers were combined, dried over $Na_2SO_4$ and evaporated under v*acuo*. The obtained crude was purified by column chromatography (Hex:EtOAc) to afford tert-butyl (5-bromo-6-fluoropyridin-3-yl)(methyl)carbamate (158 mg, 50%) as a sticky oil.

**$^{1}H$ NMR (400 MHz, $CDCl_3$):** δ 8.04 – 7.98 (m, 1H), 7.93 (dd, $J$ = 7.7, 4.6 Hz, 1H), 3.23 (s, 3H), 1.43 (s, 9H).

**$^{19}F$ NMR (376 MHz, $CDCl_3$):** δ -69.75 (1F).

##### **tert-Butyl (6-fluoro-5-formylpyridin-3-yl)(methyl)carbamate:**

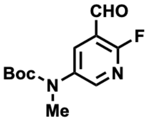


**Synthesized using General Experimental Procedure for Formylation,** sticky solid (39 mg, 99%).

**$^{1}H$ NMR (400 MHz, $CDCl_3$):** δ 10.28 (s, 1H), 8.41 (s, 1H), 8.16 (dd, $J$ = 7.9, 2.9 Hz, 1H), 3.30 (d, $J$ = 2.6 Hz, 3H), 1.47 (s, 9H).

**$^{19}F$ NMR (376 MHz, $CDCl_3$)**: δ -79.09 (1F).

**LRMS-ESI (*m/z*):** $[(M\text{-}Boc)+H]^+$ 155.00.

**(*S*)-1-(3-(Dimethylcarbamoyl)bicyclo[1.1.1]pentan-1-yl)-4-fluoro-2-(2-fluoro-5-(methylamino)pyridin-3-yl)-*N*-(1-(4-(trifluoromethyl)phenyl)ethyl)-1*H*-benzo[*d*]imidazole-7-carboxamide:**

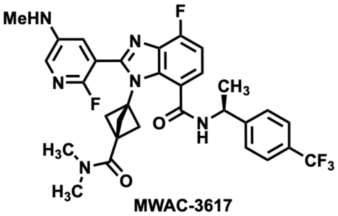


**MWAC-3617**

**Synthesized using General Experimental Procedure for Cyclization to form Benzimidazole using Acidic Condition (G)** followed by deprotection of Boc using TFA, white powder (5.0 mg, 11%, *84%* by NMR and HPLC).

**$^{1}H$ NMR (400 MHz, DMSO-$d_6$):** δ 9.51 (d, $J$ = 7.0 Hz, 1H), 7.78 – 7.65 (m, 5H), 7.50 – 7.41 (m, 1H), 7.31 (dd, $J$ = 7.9, 2.9 Hz, 1H), 7.27 – 7.19 (m, 1H), 6.19 (d, $J$ = 4.9 Hz, 1H), 5.22 (p, $J$ = 6.6 Hz, 1H), 2.84 – 2.61 (m, 9H), 2.41 – 2.23 (m, 6H), 1.51 (d, $J$ = 7.0 Hz, 3H).

**$^{19}F$ NMR (376 MHz, DMSO-$d_6$):** δ -60.79 (3F), -85.80 (1F), -125.61 (1F).

**LRMS-ESI (*m/z*):** $[M+H]^{+}$ 625.25; $[M-H]^{-}$ 623.15.

**(*S*)-1-(3-(Dimethylcarbamoyl)bicyclo[1.1.1]pentan-1-yl)-4-fluoro-2-(1*H*-pyrrolo[2,3-c]pyridin-4-yl)-*N*-(1-(4-(trifluoromethyl)phenyl)ethyl)-1*H*-benzo[*d*]imidazole-7-carboxamide:**

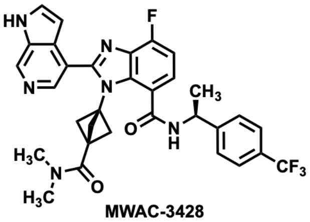


**MWAC-3428**

**Synthesized using General Experimental Procedure for Reduction and Cyclization to form Benzimidazole (B),** white powder (19.0 mg, 36%)

**$^{1}H$ NMR (400 MHz, DMSO-$d_6$):** δ 11.99 (s, 1H), 9.47 (d, $J$ = 7.9 Hz, 1H), 8.93 (s, 1H), 8.31 (s, 1H), 7.78 (t, $J$ = 2.7 Hz, 1H), 7.70 (app. q, $J$ = 8.6 Hz, 4H), 7.46 (dd, $J$ = 8.3, 5.0 Hz, 1H), 7.24 (dd, $J$ = 9.9, 8.4 Hz, 1H), 6.45 (s, 1H), 5.29 – 5.17 (m, 1H), 2.65 (s, 3H), 2.64 (s, 3H), 2.20 – 2.07 (m, 6H), 1.52 (d, $J$ = 7.1 Hz, 3H).

**$^{13}C$ NMR (126 MHz, DMSO-$d_6$):** δ 166.9, 166.4, 155.4, 154.8, 152.9, 149.2, 139.0, 135.9, 135.8, 132.8, 132.6, 131.8, 131.2, 127.6, 127.3, 126.9, 125.6, 125.3, 124.5, 124.4, 122.9, 120.2, 118.5, 107.5, 100.1, 55.3, 51.3, 48.6, 36.4, 35.8, 35.2, 22.4.

**$^{19}F$ NMR (376 MHz, DMSO-$d_6$):** δ -60.79 (3F), -125.56 (1F).

**LRMS-ESI (*m/z*):** $[M+H]^{+}$ 605.25; $[M-H]^{-}$ 603.20.

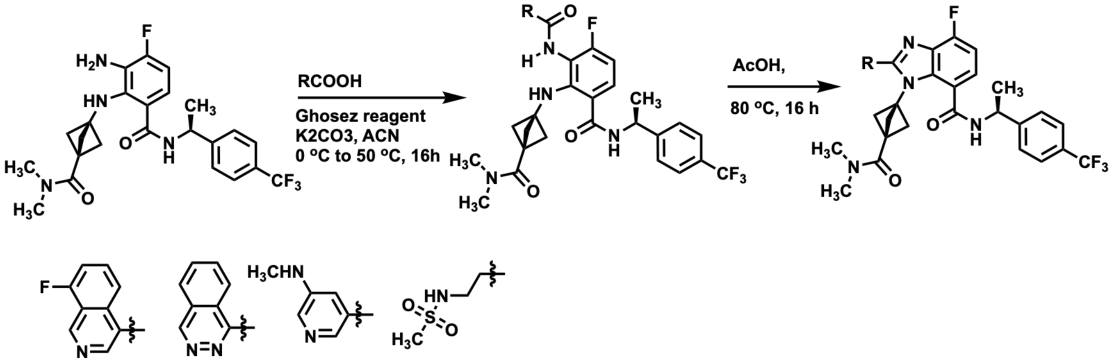


***Scheme 8b. Synthesis of different benzimidazole analogues with fluorine targeting of the back pocket (part 2)***

#### General Experimental Procedure for Amide Coupling Reaction using Ghosez Reagent (J).[5]

##### (*S*)-*N*-(2-((3-(Dimethylcarbamoyl)bicyclo[1.1.1]pentan-1-yl)amino)-6-fluoro-3-((1-(4-(trifluoromethyl)phenyl)ethyl)carbamoyl)phenyl)-8-fluoroquinoline-3-carboxamide:

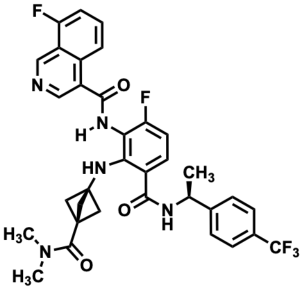


Ghosez reagent (29.2 mg, 0.219 mmol) was added to an ice-cold solution of 8-fluoroisoquinoline-4-carboxylic acid (27.9 mg, 0.146 mmol) in anhydrous acetonitrile (0.1 M) under a nitrogen atmosphere. The mixture was stirred for 30 min at 0°C, then a solution of (*S*)-3-((2-amino-3-fluoro-6-((1-(4-(trifluoromethyl)phenyl)ethyl)carbamoyl)phenyl)amino)-*N*,*N*-dimethylbicyclo[1.1.1]pentane-1-carboxamide (34.8 mg, 0.073 mmol) in anhydrous acetonitrile (0.1 M) and potassium carbonate (50.4 mg, 0.365 $N_2$ atm for 16h. The reaction was cooled, quenched with water (2 mL) and extracted with EtOAc (3 X 30 mL). The combined organic layers were washed with water (30 mL), dried over $Na_2SO_4$ and evaporated under *vacuo*. The obtained crude was purified by column chromatography (DCM:MeOH) to afford a sticky white solid (18.0 mg, 38%).

**$^1H$ NMR (400 MHz, Methanol-$d_4$):** δ 9.63 (s, 1H), 8.94 (s, 1H), 8.30 (d, *J* = 8.5 Hz, 1H), 7.97 – 7.86 (m, 2H), 7.81 – 7.74 (m, 1H), 7.72 – 7.52 (m, 5H), 7.52 – 7.42 (m, 2H), 7.13 (t, *J* = 8.7 Hz, 1H), 5.33 – 5.19 (m, 1H), 2.92 (s, 3H), 2.84 (s, 3H), 1.97 (s, 6H), 1.61 (d, *J* = 7.0 Hz, 3H).

**$^{19}F$ NMR (376 MHz, Methanol-$d_4$):** δ -63.77 (3F), -113.78 (1F), -123.72 (1F).

**LRMS-ESI (*m/z*):** $[M+H]^+$ 652.25; $[M-H]^-$ 650.35.

##### (*S*)-1-(3-(Dimethylcarbamoyl)bicyclo[1.1.1]pentan-1-yl)-4-fluoro-2-(8-fluoroisoquinolin-4-yl)-*N*-(1-(4-(trifluoromethyl)phenyl)ethyl)-1*H*-benzo[*d*]imidazole-7-carboxamide:

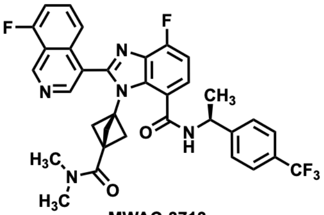


**MWAC-3713**

**Synthesized using General Experimental Procedure for Cyclization to form Benzimidazole using Acidic Condition (G),** white powder (8.0 mg, 40%).

**$^{1}H$ NMR (400 MHz, DMSO-$d_6$):** δ 9.71 (s, 1H), 9.51 (d, *J* = 7.9 Hz, 1H), 8.84 (s, 1H), 7.95 – 7.84 (m, 1H), 7.77 – 7.60 (m, 5H), 7.56 – 7.46 (m, 2H), 7.29 (dd, *J* = 9.8, 8.4 Hz, 1H), 5.23 (app p, *J* = 7.1 Hz, 1H), 2.62 (s, 6H), 2.14 – 1.98 (m, 6H), 1.52 (d, *J* = 7.0 Hz, 3H).

**$^{13}C$ NMR (126 MHz, DMSO-$d_6$):** δ 166.9, 166.1, 157.1, 152.8, 151.9, 149.1, 147.7, 145.7, 135.5, 132.9, 132.6, 129.7, 127.7, 127.3, 126.9, 125.3, 125.0, 122.9, 122.1, 120.9, 120.3, 117.6, 116.8, 116.2, 112.5, 107.7, 69.7, 55.4, 50.8, 48.6, 36.4, 35.9, 35.2, 22.5.

**$^{19}F$ NMR (376 MHz, DMSO-$d_6$):** δ -60.92 (3F), -121.79 (1F), -125.49 (1F)

**LRMS-ESI (*m/z*):** $[M+H]^{+}$ 634.20.

##### (*S*)-*N*-(2-((3-(Dimethylcarbamoyl)bicyclo[1.1.1]pentan-1-yl)amino)-6-fluoro-3-((1-(4-(trifluoromethyl)phenyl)ethyl)carbamoyl)phenyl)phthalazine-1-carboxamide:

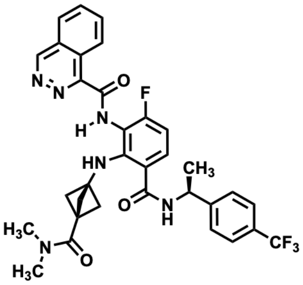


**Synthesized using General Experimental Procedure for Amide Coupling Reaction using Ghosez Reagent (J),** sticky solid (25.0 mg, 63%).

**$^{1}H$ NMR (400 MHz, Methanol-$d_4$):** δ 8.79 (dd, *J* = 14.7, 8.3 Hz, 2H), 8.51 (s, 1H), 8.04 (d, *J* = 7.9 Hz, 1H), 7.89 – 7.78 (m, 1H), 7.72 – 7.56 (m, 6H), 7.51 (t, *J* = 7.4 Hz, 1H), 7.19 (t, *J* = 7.6 Hz, 1H), 7.16 – 7.08 (m, 1H), 5.34 – 5.23 (m, 1H), 2.92 (s, 3H), 2.79 (s, 3H), 2.11 – 1.92 (m, 6H), 1.63 (d, *J* = 7.0 Hz, 3H).

**$^{19}F$ NMR (376 MHz, Methanol-$d_4$):** δ -63.83 (3F); -112.25 (1F).

**LRMS-ESI (*m/z*):** $[M+H]^{+}$ 635.20; $[M-H]^{-}$ 633.15.

##### (*S*)-1-(3-(Dimethylcarbamoyl)bicyclo[1.1.1]pentan-1-yl)-4-fluoro-2-(phthalazin-1-yl)-*N*-(1-(4-(trifluoromethyl)phenyl)ethyl)-1*H*-benzo[*d*]imidazole-7-carboxamide:

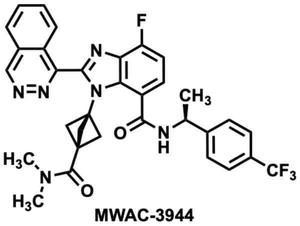


**MWAC-3944**

**Synthesized using General Experimental Procedure for Cyclization to form Benzimidazole using Acidic Condition (G),** yellow powder (13.0 mg, 54%).

**$^{1}H$ NMR (400 MHz, DMSO-$d_6$):** *atropisomers observed* δ 13.32 (*atro-1*, s, 0.75H), 9.93 (*atro*-2, s, 0.25H), 9.54 (dd, *J* = 11.7, 8.1 Hz, 1H), 8.41 – 8.34 (m, 1H), 8.21 – 8.10 (m, 1H), 8.01 – 7.86 (m, 2H), 7.76 – 7.66 (m, 4H), 7.60 – 7.50 (m, 1H), 7.38 – 7.25 (m, 1H), 5.53 – 5.09 (m, 1H), 2.76 – 2.61 (m, 6H), 2.29 (*atro-1*, s, 5H), 2.12 (*atro-2*, s, 1H), 1.53 (d, *J* = 7.0 Hz, 3H).

**$^{13}C$ NMR (126 MHz, DMSO-$d_6$):** δ 166.8, 166.3, 159.1, 153.0, 152.2, 151.6, 151.2, 150.2, 149.1, 137.4, 134.2, 132.5, 129.0, 127.4, 126.9, 126.2, 126.0, 125.6, 125.3, 122.9, 120.2, 120.2, 107.7, 72.3, 69.7, 60.2, 55.4, 51.2, 51.1, 48.5, 36.6, 35.2, 22.5.

**$^{19}F$ NMR (376 MHz, DMSO-$d_6$):** δ -60.81 (3F), -125.02 (1F).

**LRMS-ESI (*m/z*):** $[M+H]^+$ 634.10; $[M-H]^-$ 632.2.

***tert*-Butyl (S)-(5-((2-((3-(dimethylcarbamoyl)bicyclo[1.1.1]pentan-1-yl)amino)-6-fluoro-3-((1-(4-(trifluoromethyl)phenyl)ethyl)carbamoyl)phenyl)carbamoyl)pyridin-3-yl)(methyl)carbamate:**

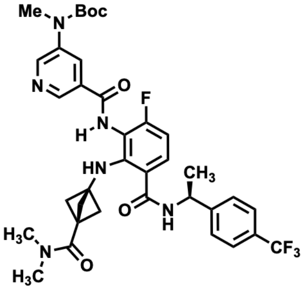


**Synthesized using General Experimental Procedure for Amide Coupling Reaction using Ghosez Reagent (J),** Off-white solid (29.0 mg, 65%). *$^1H$ NMR showed a very complex mixture of regioisomers and atropisomers and hence the intermediate has not been characterized.*

**LRMS-ESI (*m/z*):** $[M+H]^+$ 713.25; $[M-H]^-$ 711.40.

**(*S*)-1-(3-(Dimethylcarbamoyl)bicyclo[1.1.1]pentan-1-yl)-4-fluoro-2-(5-(methylamino)pyridin-3-yl)-*N*-(1-(4-(trifluoromethyl)phenyl)ethyl)-1*H*-benzo[*d*]imidazole-7-carboxamide:**

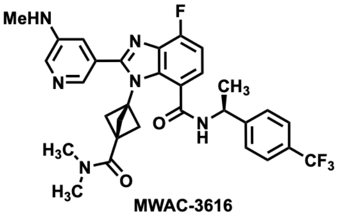


**MWAC-3616**

**Synthesized using General Experimental Procedure for Cyclization to form Benzimidazole using Acidic Condition (G) followed by deprotection of Boc using 4M HCl in dioxane**, white powder (16.0 mg, 67%).

**$^1H$ NMR (400 MHz, DMSO-$d_6$):** δ 9.49 (d, *J* = 8.0 Hz, 1H), 8.12 (d, *J* = 2.7 Hz, 1H), 8.00 (d, *J* = 1.7 Hz, 1H), 7.77 – 7.65 (m, 4H), 7.46 (dd, *J* = 8.3, 5.0 Hz, 1H), 7.22 (dd, *J* = 9.7, 8.5 Hz, 1H), 7.09 (t, *J* = 2.9 Hz, 1H), 6.31 (q, *J* = 4.8 Hz, 1H), 5.23 (p, *J* = 7.2 Hz, 1H), 2.77 (d, *J* = 5.0 Hz, 3H), 2.72 (s, 3H), 2.70 (s, 3H), 2.30 (s, 6H), 1.52 (d, *J* = 7.1 Hz, 3H).

**$^{13}C$ NMR (126 MHz, DMSO-$d_6$):** δ 166.9, 166.4, 155.6, 155.4, 152.9, 149.2, 145.1, 137.0, 136.3, 135.9, 132.4, 132.2, 127.6, 127.3, 126.9, 125.6, 125.3, 125.2, 124.6, 122.9, 117.7, 107.7, 107.5, 55.7, 51.3, 48.4, 36.7, 36.5, 35.2, 29.2, 22.4.

**$^{19}F$ NMR (376 MHz, DMSO-$d_6$):** δ -60.80 (3F), -125.45 (1F).

**LRMS-ESI (*m/z*):** $[M+H]^+$ 595.20; $[M-H]^-$ 593.30.

##### (*S*)-3-((3-Fluoro-2-(3-(methylsulfonamido)propanamido)-6-((1-(4-(trifluoromethyl)phenyl)ethyl)carbamoyl)phenyl)amino)-*N*,*N*-dimethylbicyclo[1.1.1]pentane-1-carboxamide:

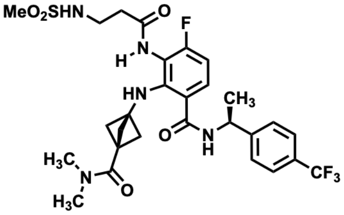


**Synthesized using General Experimental Procedure for Amide Coupling Reaction using Ghosez Reagent (J),** sticky solid (25.0 mg, 95%).

**$^1H$ NMR (400 MHz, Methanol-$d_4$):** δ 7.75 (dd, $J$ = 8.8, 6.1 Hz, 1H), 7.70 – 7.57 (m, 5H), 7.05 (t, $J$ = 8.9 Hz, 1H), 5.26 (app p, $J$ = 7.5 Hz, 1H), 3.45 (t, $J$ = 6.3 Hz, 2H), 3.21 (q, $J$ = 7.3 Hz, 1H), 2.97 (s, 6H), 2.86 (s, 3H), 2.75 (t, $J$ = 6.3 Hz, 2H), 1.97 (s, 6H), 1.58 (d, $J$ = 7.0 Hz, 3H).

**$^{19}F$ NMR (376 MHz, Methanol-$d_4$):** δ -63.87 (3F), -115.27 (1F).

**LRMS-ESI (*m/z*):** $[M+H]^+$ 628.20; $[M-H]^-$ 626.15.

##### (*S*)-1-(3-(Dimethylcarbamoyl)bicyclo[1.1.1]pentan-1-yl)-4-fluoro-2-(2-(methylsulfonamido)ethyl)-*N*-(1-(4-(trifluoromethyl)phenyl)ethyl)-1*H*-benzo[*d*]imidazole-7-carboxamide:

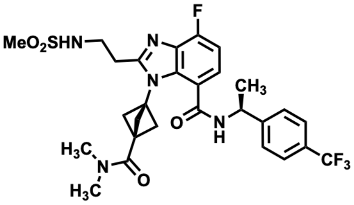


**Synthesized using General Experimental Procedure for Cyclization to form Benzimidazole using Acidic Condition (G),** white powder (19.0 mg, 70%).

**$^1H$ NMR (400 MHz, DMSO-$d_6$):** δ 9.43 (d, $J$ = 8.0 Hz, 1H), 7.73 (d, $J$ = 8.4 Hz, 2H), 7.67 (d, $J$ = 8.3 Hz, 2H), 7.26 (dd, $J$ = 8.3, 5.2 Hz, 1H), 7.17 (t, $J$ = 5.7 Hz, 1H), 7.11 (dd, $J$ = 9.9, 8.4 Hz, 1H), 5.25 – 5.13 (m, 1H), 3.60 – 3.46 (m, 2H), 3.21 (t, $J$ = 7.2 Hz, 2H), 2.96 (s, 3H), 2.89 (s, 3H), 2.80 (s, 3H), 2.76 – 2.68 (m, 6H), 1.50 (d, $J$ = 7.1 Hz, 3H).

**$^{13}C$ NMR (126 MHz, DMSO-$d_6$):** δ 167.9, 167.2, 156.0, 155.2, 152.7, 149.6, 149.6, 134.9, 132.2, 132.0, 128.1, 127.8, 127.4, 126.1, 125.8, 124.3, 123.4, 120.3, 107.4, 107.3, 56.3, 50.7, 48.9, 37.2, 36.7, 35.8, 30.6, 22.9.

**$^{19}F$ NMR (376 MHz, DMSO-$d_6$):** δ -60.78 (3F), -126.74 (1F).

**LRMS-ESI (*m/z*):** $[M+H]^+$ 610.20; $[M-H]^-$ 608.20.

### 12. $M^{pro}$ Inhibitory Potency, Binding Affinity, and Antiviral Activity of Analogues Containing Favorable Modifications:

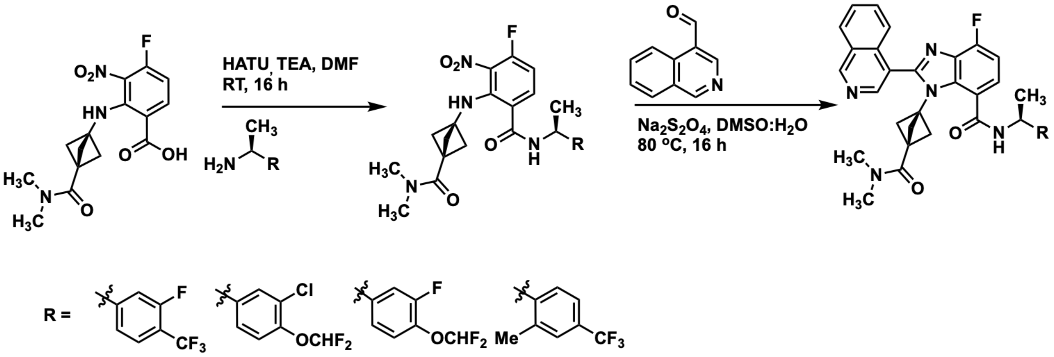


***Scheme 9a. Synthesis of optimized benzimidazole analogues employing best modifications***

#### (*S*)-3-((3-Fluoro-6-((1-(3-fluoro-4-(trifluoromethyl)phenyl)ethyl)carbamoyl)-2-nitrophenyl)amino)-*N*,*N*-dimethylbicyclo[1.1.1]pentane-1-carboxamide:

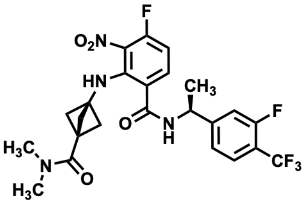


**Synthesized using General Experimental Procedure for Amide Coupling (C),** yellow oil (72.0 mg, 92%).

**$^1H$ NMR (400 MHz, $CDCl_3$):** δ 8.71 (d, $J$ = 6.7 Hz, 1H), 8.14 (dd, $J$ = 9.0, 6.0 Hz, 1H), 7.58 (t, $J$ = 7.7 Hz, 1H), 7.23 (d, $J$ = 8.1 Hz, 1H), 7.18 (d, $J$ = 11.3 Hz, 1H), 7.08 (t, $J$ = 8.9 Hz, 1H), 5.75-5.60 (bs, 1H), 5.30 – 5.19 (m, 1H), 2.93 (s, 3H), 2.89 (s, 3H), 2.13 – 2.05 (m, 6H), 1.59 (d, $J$ = 7.0 Hz, 3H).

**$^{19}F$ NMR (376 MHz, $CDCl_3$):** δ -61.27 (3F), -113.42 (1F), -114.01 (1F).

**LRMS-ESI (*m/z*):** $[M+H]^+$ 527.17; $[M-H]^-$ 525.20.

#### (*S*)-*N*-(1-(3-Fluoro-4-(trifluoromethyl)phenyl)ethyl)-1-(3-(dimethylcarbamoyl)bicyclo[1.1.1]pentan-1-yl)-4-fluoro-2-(isoquinolin-4-yl)-1*H*-benzo[*d*]imidazole-7-carboxamide:

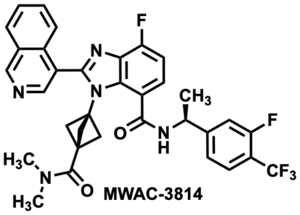


**MWAC-3814**

**Synthesized using General Experimental Procedure for Reduction and Cyclization to form Benzimidazole (B),** white powder (12.0 mg, 28%).

**$^1H$ NMR (400 MHz, DMSO-$d_6$):** δ 9.57 (d, $J$ = 0.8 Hz, 1H), 9.50 (d, $J$ = 7.9 Hz, 1H), 8.71 (s, 1H), 8.32 (d, $J$ = 8.2 Hz, 1H), 7.89 (t, $J$ = 7.6 Hz, 1H), 7.85 – 7.74 (m, 2H), 7.69 (t, $J$ = 7.2 Hz, 1H), 7.61 (dd, $J$ = 12.1, 3.9 Hz, 1H), 7.56 – 7.48 (m, 2H), 7.30 (dd, $J$ = 9.9, 8.3 Hz, 1H), 5.23 (app p, $J$ = 7.1 Hz, 1H), 2.64 (s, 3H), 2.62 (s, 3H), 2.12 – 1.98 (m, 6H), 1.52 (d, $J$ = 7.1 Hz, 3H).

**$^{13}C$ NMR (126 MHz, DMSO-$d_6$):** δ 167.6, 167.5, 166.6, 155.2, 153.4, 153.3, 153.3, 145.1, 134.6, 134.6, 133.1, 133.0, 132.5, 128.8, 128.0, 128.0, 127.8, 127.2, 123.3, 123.1, 123.1, 120.5, 115.3, 115.1, 108.1, 55.8, 51.4, 51.3, 48.8, 36.9, 36.4, 36.4, 35.6, 22.8.

**$^{19}F$ NMR (376 MHz, DMSO-$d_6$):** δ -59.75 (3F), -115.75 (1F), -125.39 (1F).

**LRMS-ESI (*m/z*):** $[M+H]^+$ 634.20; $[M-H]^-$ 632.15.

##### (*S*)-*N*-(1-(3-Chloro-4-methoxyphenyl)ethylidene)-2-methylpropane-2-sulfinamide:

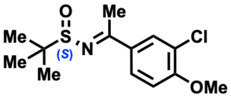


**Synthesized using General Experimental Procedure for Ellman Imine formation,** yellow oil (2.70 g, 87%).

**$^1H$ NMR (400 MHz, $CDCl_3$):** δ 7.94 (d, *J* = 2.0 Hz, 1H), 7.79 (dd, *J* = 8.7, 2.1 Hz, 1H), 6.94 (d, *J* = 8.7 Hz, 1H), 3.95 (s, 3H), 2.71 (s, 3H), 1.31 (s, 9H).

**LRMS-ESI (*m/z*):** $[M+H]^+$ 288.00.

##### (*S*)-*N*-((*S*)-1-(3-Chloro-4-methoxyphenyl)ethyl)-2-methylpropane-2-sulfinamide:

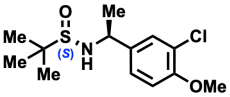


**Synthesized using General Experimental Procedure for Stereoselective Imine reduction,** yellow oil (648 mg, 46%).

**$^1H$ NMR (400 MHz, $CDCl_3$):** δ 7.35 (d, *J* = 2.2 Hz, 1H), 7.21 (dd, *J* = 8.5, 2.2 Hz, 1H), 6.89 (d, *J* = 8.5 Hz, 1H), 4.52 – 4.42 (m, 1H), 3.89 (s, 3H), 3.37 – 3.31 (m, 1H), 1.48 (d, *J* = 6.5 Hz, 3H), 1.23 (s, 9H).

**LRMS-ESI (*m/z*):** $[M+H]^+$ 290.25.

##### (*S*)-1-(3-Chloro-4-methoxyphenyl)ethan-1-amine hydrochloride:

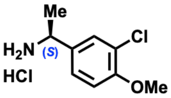


**Synthesized using General Experimental Procedure for Sulfinamide Deprotection,** white solid (439 mg, 89%, *ee* = 99% determined by SFC).

**$^1H$ NMR (400 MHz, DMSO-$d_6$):** δ 8.53 (s, 3H), 7.63 (d, *J* = 2.1 Hz, 1H), 7.47 (dd, *J* = 8.6, 2.1 Hz, 1H), 7.19 (d, *J* = 8.6 Hz, 1H), 4.41 – 4.30 (m, 1H), 3.86 (s, 3H), 1.49 (d, *J* = 6.8 Hz, 3H).

**LRMS-ESI (*m/z*):** $[M+H]^+$ 186.05.

#### General Experimental Procedure for Methoxyphenol Deprotection using $BBr_3$:

##### (*S*)-4-(1-Aminoethyl)-2-chlorophenol hydrobromide:

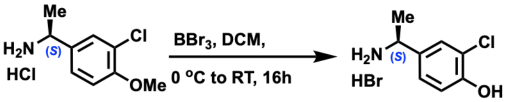


A 1M solution of $BBr_3$ (1.23 mL, 1.23 mmol) in DCM was slowly added (dropwise) to an ice-cold suspension of (*S*)-1-(3-chloro-4-methoxyphenyl)ethan-1-amine hydrochloride (76.3 mg, 0.410 mmol) in anhydrous DCM (0.05 M). The mixture was stirred 30 min at 0°C and then warmed to room temperature and stirred for 16h. The reaction mixture was evaporated under *vacuo*, and the residue was triturated in diethyl ether, affording (*S*)-4-(1-aminoethyl)-2-chlorophenol hydrobromide as an orange solid (98.0 mg, 95%).

**$^1H$ NMR (400 MHz, DMSO-$d_6$):** δ 10.38 (s, 1H), 8.13 (s, 3H), 7.49 (d, *J* = 2.2 Hz, 1H), 7.25 (dd, *J* = 8.4, 2.2 Hz, 1H), 7.00 (d, *J* = 8.4 Hz, 1H), 4.33 (app p, *J* = 6.1 Hz, 1H), 1.45 (d, *J* = 6.8 Hz, 3H).

**LRMS-ESI (*m/z*):** $[M+H]^+$ 172.05.

##### (*S*)-3-((6-((1-(3-Chloro-4-hydroxyphenyl)ethyl)carbamoyl)-3-fluoro-2-nitrophenyl)amino)-*N*,*N*-dimethylbicyclo[1.1.1]pentane-1-carboxamide:

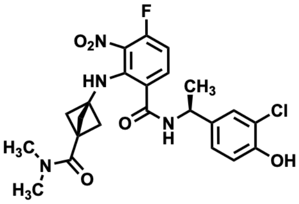


**Synthesized using General Experimental Procedure for Amide Coupling (C),** yellow oil (91.0 mg, 63%).

**$^1H$ NMR (400 MHz, $CDCl_3$):** δ 8.50 (d, *J* = 7.4 Hz, 1H), 8.16 (dd, *J* = 9.0, 6.0 Hz, 1H), 7.33 (d, *J* = 2.2 Hz, 1H), 7.18 (dd, *J* = 8.4, 2.2 Hz, 1H), 7.07 (t, *J* = 8.9 Hz, 1H), 7.00 (d, *J* = 8.4 Hz, 1H), 5.64 (s, 1H), 5.18 (app p, *J* = 7.0 Hz, 1H), 2.91 (s, 3H), 2.88 (s, 3H), 2.00 (s, 6H), 1.55 (d, *J* = 6.9 Hz, 3H).

**$^{19}F$ NMR (376 MHz, $CDCl_3$):** δ -114.53 (1F).

**LRMS-ESI (*m/z*):** $[M+H]^+$ 491.05.

#### General Experimental Procedure for Synthesis of O-alkylation ($-CHF_2$):

##### (*S*)-3-((6-((1-(3-Chloro-4-(difluoromethoxy)phenyl)ethyl)carbamoyl)-3-fluoro-2-nitrophenyl)amino)-*N*,*N*-dimethylbicyclo[1.1.1]pentane-1-carboxamide:

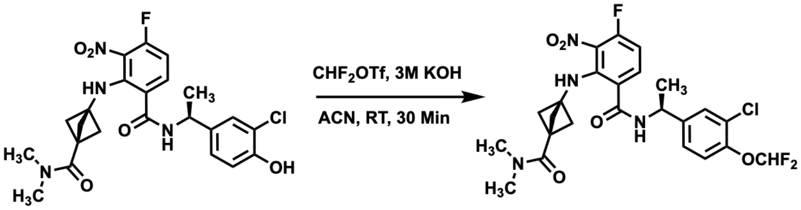


A 3M aqueous solution of potassium hydroxide (360 mL, 1.08 mmol) was added dropwise to a solution of *S*)-3-((6-((1-(3-chloro-4-hydroxyphenyl)ethyl)carbamoyl)-3-fluoro-2-nitrophenyl)amino)-*N*,*N*-dimethylbicyclo[1.1.1]pentane-1-carboxamide (44.3 mg, 0.090 mmol) in acetonitrile (0.3 M). The mixture was stirred for 20 min at 0°C, and then difluoromethyl trifluoromethanesulfonate (54.0 mg, 0.270 mmol) was added and the mixture stirred for 10 min at 0°C then warmed to room temperature and stirred for 30 min. The reaction was quenched with saturated $NH_4Cl$ (1 mL) and extracted with EtOAc (3 X 30 mL). The combined organic phases were washed with saturated aqueous $NH_4Cl$ (30 mL), water (30 mL) and brine (30 mL). After drying over $Na_2SO_4$, the solvents were evaporated under vacuo and the crude material was purified by column chromatography (Hex:EtOAc) to afford (*S*)-3-((6-((1-(3-chloro-4-(difluoromethoxy)phenyl)ethyl)carbamoyl)-3-fluoro-2-nitrophenyl)amino)-*N*,*N*-dimethylbicyclo[1.1.1]pentane-1-carboxamide as yellow oil (31.0 mg, 63%).

**$^1$H NMR (400 MHz, $CDCl_3$):** δ 8.56 (d, *J* = 7.2 Hz, 1H), 8.11 – 8.00 (m, 1H), 7.38 (d, *J* = 2.0 Hz, 1H), 7.23 – 7.10 (m, 2H), 6.99 (t, *J* = 8.8 Hz, 1H), 6.47 (t, *J* = 73.4 Hz, 1H), 5.69 (s, 1H), 5.21 – 5.10 (m, 1H), 2.85 (s, 3H), 2.81 (s, 3H), 1.94 (m, 6H), l1.50 (d, *J* = 6.9 Hz, 3H).

**$^{19}$F NMR (377 MHz, $CDCl_3$):** δ -81.41 (1F), -81.61 (1F), -114.33 (1F).

**LRMS-ESI (*m/z*):** $[M+H]^+$ 541.10; $[M-H]^-$ 539.15.

##### (*S*)-*N*-(1-(3-Chloro-4-(difluoromethoxy)phenyl)ethyl)-1-(3-(dimethylcarbamoyl)bicyclo[1.1.1]pentan-1-yl)-4-fluoro-2-(isoquinolin-4-yl)-1*H*-benzo[*d*]imidazole-7-carboxamide:

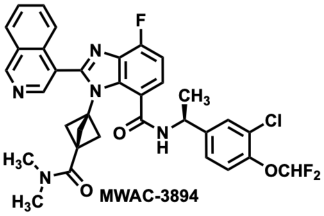

MWAC-3894

**Synthesized using General Experimental Procedure for Reduction and Cyclization to form Benzimidazole (B),** white powder (16.0 mg, 22%).

**$^1$H NMR (400 MHz, DMSO-$d_6$):** δ 9.56 (s, 1H), 9.42 (d, *J* = 8.1 Hz, 1H), 8.71 (s, 1H), 8.32 (d, *J* = 8.0 Hz, 1H), 7.89 (t, *J* = 7.6 Hz, 1H), 7.85 – 7.77 (m, 1H), 7.69 (app q, *J* = 6.1 Hz, 2H), 7.52 – 7.44 (m, 2H), 7.37 – 7.27 (m, 2H), 7.24 (t, *J* = 73.3 Hz, 1H), 5.15 (app p, *J* = 7.0 Hz, 1H), 2.64 (s, 3H), 2.63 (s, 3H), 2.11 – 1.95 (m, 6H), 1.49 (d, *J* = 7.0 Hz, 3H).

**$^{13}$C NMR (126 MHz, DMSO-$d_6$):** δ 167.3, 166.6, 165.2, 155.8, 155.1, 153.3, 153.0, 145.8, 143.7, 135.6, 134.5, 133.1, 132.5, 128.8, 127.9, 126.9, 125.2, 124.7, 124.5, 123.3, 121.1, 120.7, 119.5, 116.9, 114.3, 108.3, 108.1, 55.8, 51.3, 48.4, 36.9, 36.4, 35.7, 23.0.

**$^{19}$F NMR (376 MHz, DMSO-$d_6$):** δ -81.92 (1F), -82.11 (1F), -125.51 (1F).

**LRMS-ESI (*m/z*):** $[M+H]^+$ 648.15; $[M-H]^-$ 646.10.

##### (*S*)-4-(1-Aminoethyl)-2-fluorophenol hydrobromide:

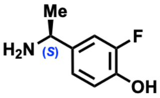

**Synthesized using General Experimental Procedure for Methoxyphenol Deprotection using $BBr_3$,** brown solid (154 mg, 67%). Note: The reaction was performed with enantiomerically pure ((*S*)-1-(3-fluoro-4-methoxyphenyl)ethan-1-amine hydrochloride.

**$^1$H NMR (400 MHz, DMSO-$d_6$):** δ 8.22 (s, 3H), 7.31 (dd, *J* = 12.4, 2.1 Hz, 1H), 7.11 (dd, *J* = 8.4, 1.8 Hz, 1H), 7.02 – 6.94 (m, 1H), 4.41 – 4.25 (m, 1H), 1.46 (d, *J* = 6.8 Hz, 3H).

**$^{19}$F NMR (376 MHz, DMSO-$d_6$):** δ -135.67 (1F).

**LRMS-ESI (*m/z*):** $[M+H]^+$ 156.10.

**(*S*)-3-((6-((1-(3-Fluoro-4-hydroxyphenyl)ethyl)carbamoyl)-3-fluoro-2-nitrophenyl)amino)-*N*,*N*-dimethylbicyclo[1.1.1]pentane-1-carboxamide:**

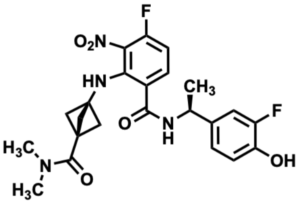


**Synthesized using General Experimental Procedure for Amide Coupling (C),** yellow oil (78.0 mg, 74%).

**$^1H$ NMR (400 MHz, $CDCl_3$):** δ 8.34 (d, $J$ = 7.4 Hz, 1H), 8.05 (dd, $J$ = 8.9, 5.9 Hz, 1H), 7.37 – 7.28 (m, 3H), 6.98 (t, $J$ = 8.9 Hz, 1H), 6.40 (s, 1H), 5.24 (app p, $J$ = 7.0 Hz, 1H), 2.97 (s, 3H), 2.87 (s, 3H), 2.09 (s, 6H), 1.58 (d, $J$ = 7.0 Hz, 3H).

**$^{19}F$ NMR (376 MHz, $CDCl_3$):** δ -115.07 (1F), -133.70 (1F).

**LRMS-ESI (*m/z*):** $[M+H]^+$ 475.15.

**(*S*)-3-((6-((1-(3-Fluoro-4-(difluoromethoxy)phenyl)ethyl)carbamoyl)-3-fluoro-2-nitrophenyl)amino)-*N*,*N*-dimethylbicyclo[1.1.1]pentane-1-carboxamide:**

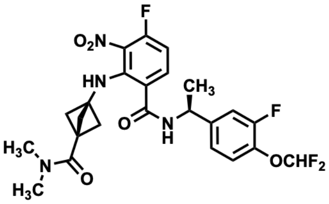


**Synthesized using General Experimental Procedure for Synthesis of O-alkylation (-$CHF_2$),** yellow sticky solid (21.0 mg, 44%).

**$^1H$ NMR (400 MHz, $CDCl_3$):** δ 8.62 (d, $J$ = 7.2 Hz, 1H), 8.16 (dd, $J$ = 9.0, 6.0 Hz, 1H), 7.23 (t, $J$ = 8.0 Hz, 1H), 7.18 (dd, $J$ = 11.0, 2.0 Hz, 1H), 7.15 – 7.12 (m, 1H), 7.08 (t, $J$ = 8.9 Hz, 1H), 6.55 (t, $J$ = 73.4 Hz, 1H), 5.66 (s, 1H), 5.23 (app p, $J$ = 7.0 Hz, 1H), 2.92 (s, 3H), 2.88 (s, 3H), 2.02 (s, 6H), 1.57 (d, $J$ = 6.9 Hz, 3H).

**$^{19}F$ NMR (376 MHz, $CDCl_3$):** δ -81.60 (1F), -81.79 (1F), -114.23 (1F), -128.68 (1F).

**LRMS-ESI (*m/z*):** $[M+H]^+$ 525.05; $[M-H]^-$ 523.20.

**(*S*)-3-((2-Amino-6-((1-(4-(difluoromethoxy)-3-fluorophenyl)ethyl)carbamoyl)-3-fluorophenyl)amino)-*N*,*N*-dimethylbicyclo[1.1.1]pentane-1-carboxamide:**

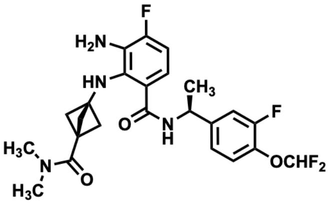


**Synthesized using General Experimental Procedure for Reduction of Nitro to Amine using $SnCl_2$,** white solid (33.0 mg, 83%).

**$^1H$ NMR (400 MHz, Methanol-$d_4$):** δ 7.36 – 7.30 (m, 1H), 7.26 (d, $J$ = 4.0 Hz, 2H), 6.93 (dd, $J$ = 8.6, 5.9 Hz, 1H), 6.88 – 6.84 (m, 1H), 6.81 (t, $J$ = 73.4 Hz, 1H), 5.20 – 5.09 (m, 1H), 2.99 (s, 3H), 2.87 (s, 3H), 2.03 – 1.90 (m, 6H), 1.54 (d, $J$ = 7.1 Hz, 3H).

**$^{19}F$ NMR (376 MHz, Methanol-$d_4$):** δ -83.57 (1F), -83.76 (1F), -130.43 (1F), -132.10 (1F).

**LRMS-ESI (*m/z*):** $[M+H]^+$ 495.10; $[M-H]^-$ 493.20.

##### (*S*)-*N*-(1-(3-Fluoro-4-(difluoromethoxy)phenyl)ethyl)-1-(3-(dimethylcarbamoyl)bicyclo[1.1.1]pentan-1-yl)-4-fluoro-2-(isoquinolin-4-yl)-1*H*-benzo[*d*]imidazole-7-carboxamide:

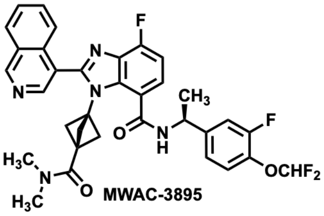


MWAC-3895

**Synthesized using General Experimental Procedure for Cyclization to form Benzimidazole using Acidic Condition (G),** white powder (23.0 mg, 55%).

**$^{1}H$ NMR (400 MHz, DMSO-$d_6$):** δ 9.57 (s, 1H), 9.42 (d, $J$ = 8.0 Hz, 1H), 8.71 (s, 1H), 8.32 (d, $J$ = 8.1 Hz, 1H), 7.89 (t, $J$ = 7.7 Hz, 1H), 7.82 (t, $J$ = 7.5 Hz, 1H), 7.69 (d, $J$ = 8.3 Hz, 1H), 7.54 – 7.44 (m, 2H), 7.37 – 7.24 (m, 3H), 7.20 (t, $J$ = 73.3 Hz, 1H), 5.16 (app p, $J$ = 7.2 Hz, 1H), 2.65 (s, 3H), 2.63 (s, 3H), 2.12 – 1.89 (m, 6H), 1.49 (d, $J$ = 7.0 Hz, 3H).

**$^{13}C$ NMR (126 MHz, DMSO-$d_6$):** δ 167.4, 166.6, 155.8, 154.7, 153.0, 152.2, 145.1, 144.4, 136.9, 135.6, 134.6, 133.0, 132.5, 128.8, 127.8, 125.3, 124.5, 123.3, 122.6, 120.7, 119.4, 116.8, 115.4, 115.2, 114.2, 108.3, 108.1, 55.8, 51.3, 48.5, 36.9, 36.4, 35.7, 22.9.

**$^{19}F$ NMR (376 MHz, DMSO-$d_6$):** δ -81.91 (1F), -82.11 (1F), -125.56 (1F), -130.96 (1F).

**LRMS-ESI (*m/z*):** $[M+H]^{+}$ 632.20; $[M-H]^{-}$ 630.10.

##### (*S*)-2-Methyl-*N*-(1-(2-methyl-4-(trifluoromethyl)phenyl)ethylidene)propane-2-sulfinamide:

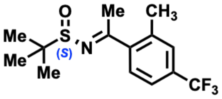


**Synthesized using General Experimental Procedure for Ellman Imine Formation,** white solid (63.0 mg, 63%).

**$^{1}H$ NMR (400 MHz, $CDCl_3$):** δ 7.51 – 7.43 (m, 2H), 7.38 (d, $J$ = 8.2 Hz, 1H), 2.69 (s, 3H), 2.44 (s, 3H), 1.41 (s, 9H).

**$^{19}F$ NMR (376 MHz, $CDCl_3$):** δ -62.88 (3F).

##### (*S*)-2-Methyl-*N*-((*S*)-1-(2-methyl-4-(trifluoromethyl)phenyl)ethyl)propane-2-sulfinamide:

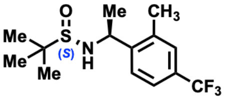


**Synthesized using General Experimental Procedure for Stereoselective Imine Reduction,** yellow oil (31.0 mg, 20%).

**$^{1}H$ NMR (400 MHz, $CDCl_3$):** δ 7.51 (d, $J$ = 8.2 Hz, 1H), 7.46 (d, $J$ = 8.5 Hz, 1H), 7.41 (s, 1H), 4.86 – 4.73 (m, 1H), 3.37 (s, 1H), 2.43 (s, 3H), 1.48 (d, $J$ = 6.5 Hz, 3H), 1.23 (s, 9H).

**$^{19}F$ NMR (376 MHz, $CDCl_3$):** δ -62.61 (3F).

##### (*S*)-1-(2-Methyl-4-(trifluoromethyl)phenyl)ethan-1-amine hydrochloride:

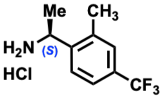


**Synthesized using General Experimental Procedure for Sulfinamide Deprotection,** white solid (23.0 mg, 95%).

**$^{1}$H NMR (400 MHz, Methanol-$d_4$):** δ 7.69 – 7.60 (m, 3H), 4.81 (q, $J$ = 6.8 Hz, 1H), 2.52 (s, 3H), 1.63 (d, $J$ = 6.8 Hz, 3H).

**$^{19}$F NMR (376 MHz, Methanol-$d_4$):** δ -64.39 (3F).

##### (*S*)-3-((3-Fluoro-6-((1-(2-methyl-4-(trifluoromethyl)phenyl)ethyl)carbamoyl)-2-nitrophenyl)amino)-*N*,*N*-dimethylbicyclo[1.1.1]pentane-1-carboxamide:

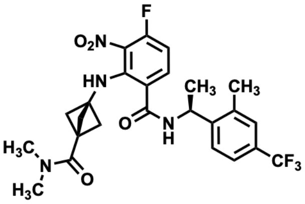


**Synthesized using General Experimental Procedure for Amide Coupling (C),** yellow solid (46.0 mg, 94%). *Note: a major impurity coeluted from column chromatography. The mixture was directly carried to the next step*

**LRMS-ESI (*m/z*):** $[M+H]^+$ 523.10; $[M-H]^-$ 522.35.

##### (*S*)-3-((3-Fluoro-6-((1-(2-methyl-4-(trifluoromethyl)phenyl)ethyl)carbamoyl)-2-nitrophenyl)amino)-*N*,*N*-dimethylbicyclo[1.1.1]pentane-1-carboxamide:

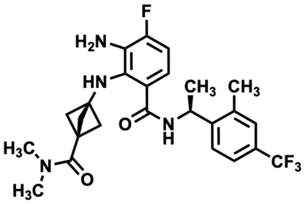


**Synthesized using General Experimental Procedure for Reduction of Nitro to Amine using $SnCl_2$** and crude was carried to next step without purification, light pink solid (40.0 mg, 96%).

**LRMS-ESI (*m/z*):** $[M+H]^+$ 493.20; $[M-H]^-$ 491.15.

##### (*S*)-1-(3-(Dimethylcarbamoyl)bicyclo[1.1.1]pentan-1-yl)-4-fluoro-2-(isoquinolin-4-yl)-*N*-(1-(2-methyl-4-(trifluoromethyl)phenyl)ethyl)-1*H*-benzo[*d*]imidazole-7-carboxamide:

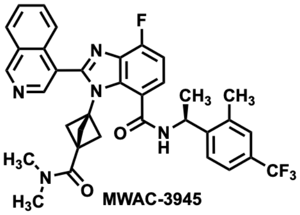


**MWAC-3945**

**Synthesized using General Experimental Procedure for Cyclization to form Benzimidazole using Acidic Condition (G),** white powder (2.0 mg, 4%).

**$^{1}$H NMR (400 MHz, DMSO-$d_6$):** δ 9.57 (s, 1H), 9.55 (s, 1H), 8.70 (d, $J$ = 1.9 Hz, 1H), 8.32 (d, $J$ = 8.1 Hz, 1H), 7.95 – 7.86 (m, 1H), 7.82 (t, $J$ = 8.1 Hz, 1H), 7.77 – 7.62 (m, 2H), 7.58 (d, $J$ = 8.3 Hz, 1H), 7.55 – 7.52 (m, 1H), 7.48 (dd, $J$ = 8.4, 5.0 Hz, 1H), 7.29 (dd, $J$ = 9.9, 8.3 Hz, 1H), 5.39 – 5.28 (m, 1H), 2.66 – 2.59 (m, 6H), 2.51 (s, 3H), 2.10 – 1.92 (m, 6H), 1.47 (d, $J$ = 7.0 Hz, 3H).

**$^{19}$F NMR (376 MHz, DMSO-$d_6$):** δ -60.81 (3F), -126.24 (1F).

**LRMS-ESI (*m/z*):** $[M+H]^+$ 630.40; $[M-H]^-$ 628.30.

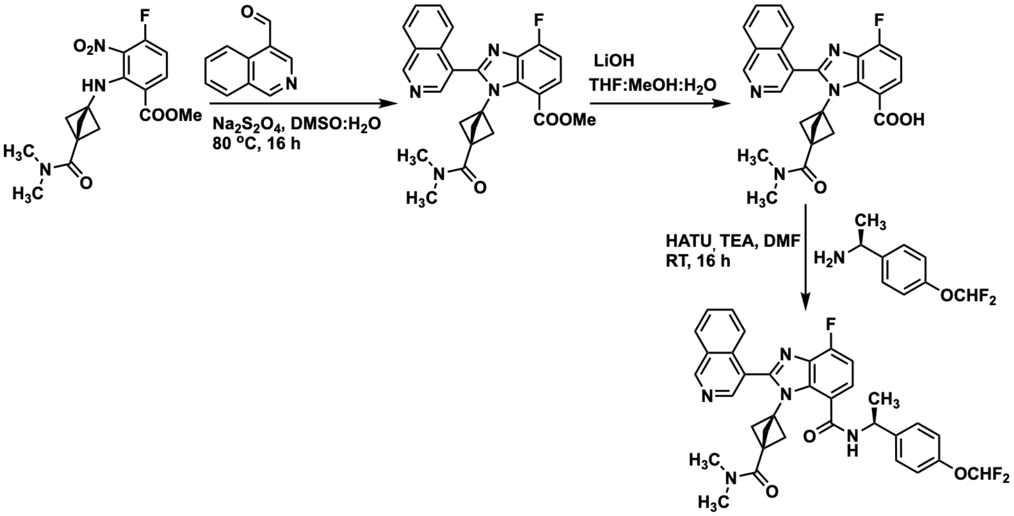


***Scheme 9b. Synthesis of final benzimidazole analogues based on SAR study (part 1)***

**Methyl 1-(3-(dimethylcarbamoyl)bicyclo[1.1.1]pentan-1-yl)-4-fluoro-2-(isoquinolin-4-yl)-1*H*-benzo[*d*]imidazole-7-carboxylate:**

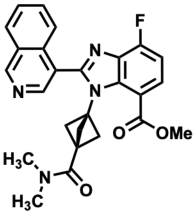


**Synthesized using General Experimental Procedure for Reduction and Cyclization to form Benzimidazole (B),** white powder (71.0 mg, 51%).

**$^1H$ NMR (400 MHz, $CDCl_3$):** δ 9.39 (s, 1H), 8.78 (s, 1H), 8.09 (d, $J$ = 8.0 Hz, 1H), 8.04 (d, $J$ = 8.4 Hz, 1H), 7.82 – 7.67 (m, 3H), 7.08 (t, $J$ = 8.8 Hz, 1H), 3.99 (s, 3H), 2.84 (s, 3H), 2.78 (s, 3H), 2.28 – 2.20 (m, 6H).

**$^{19}F$ NMR (376 MHz, $CDCl_3$):** δ -120.05 (1F).

**LRMS-ESI (*m/z*):** $[M+H]^+$ 459.35.

**1-(3-(Dimethylcarbamoyl)bicyclo[1.1.1]pentan-1-yl)-4-fluoro-2-(isoquinolin-4-yl)-1*H*-benzo[*d*]imidazole-7-carboxylic acid:**

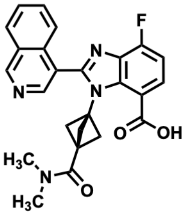


**Synthesized using General Experimental Procedure for Hydrolysis of Methyl Ester to Acid (F),** white powder (11.0 mg, 16%).

**$^1H$ NMR (400 MHz, Methanol-$d_4$):** δ 9.52 (s, 1H), 8.76 (s, 1H), 8.31 (d, $J$ = 8.2 Hz, 1H), 8.01 – 7.90 (m, 2H), 7.88 – 7.82 (m, 1H), 7.79 (dd, $J$ = 8.4, 5.1 Hz, 1H), 7.19 (dd, $J$ = 9.5, 8.6 Hz, 1H), 2.91 (s, 3H), 2.78 (s, 3H), 2.38 – 2.27 (m, 6H).

**$^{19}F$ NMR (376 MHz, Methanol-$d_4$):** δ -125.06 (1F).

**LRMS-ESI (*m/z*):** $[M+H]^+$ 445.20; $[M-H]^-$ 443.10.

**(*S*)-*N*-(1-(4-(Difluoromethoxy)phenyl)ethyl)-1-(3-(dimethylcarbamoyl)bicyclo[1.1.1]pentan-1-yl)-4-fluoro-2-(isoquinolin-4-yl)-1*H*-benzo[*d*]imidazole-7-carboxamide:**

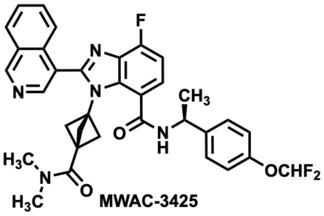


MWAC-3425

**Synthesized using General Experimental Procedure for Amide Coupling (C),** white powder (9.0 mg, 70%).

**$^1H$ NMR (400 MHz, DMSO-$d_6$):** δ 9.57 (s, 1H), 9.40 (d, *J* = 8.1 Hz, 1H), 8.70 (s, 1H), 8.32 (d, *J* = 8.0 Hz, 1H), 7.89 (t, *J* = 7.5 Hz, 1H), 7.82 (t, *J* = 7.3 Hz, 1H), 7.68 (d, *J* = 8.3 Hz, 1H), 7.54 – 7.41 (m, 3H), 7.32 – 7.23 (m, 1H), 7.17 – 7.09 (m, 2H), 7.19 (t, *J* = 74.3 Hz, 1H), 5.14 (app p, *J* = 7.0 Hz, 1H), 2.64 (s, 3H), 2.64 (s, 3H), 2.11 – 1.96 (m, 6H), 1.49 (d, *J* = 6.9 Hz, 3H).

**$^{13}C$ NMR (126 MHz, DMSO-$d_6$):** δ 166.8, 166.2, 155.3, 154.7, 152.4, 149.7, 149.7, 149.7, 144.6, 141.3, 134.1, 132.6, 132.5, 132.1, 128.3, 128.3, 127.8, 127.4, 124.0, 122.9, 120.4, 118.9, 118.7, 116.4, 113.8, 107.6, 69.7, 55.4, 50.8, 48.2, 36.4, 35.9, 35.2, 22.5.

**$^{19}F$ NMR (376 MHz, DMSO-$d_6$):** δ -81.55 (1F), -81.75 (1F), -125.73 (1F).

**LRMS-ESI (*m/z*):** $[M+H]^+$ 614.15; $[M-H]^-$ 612.30.

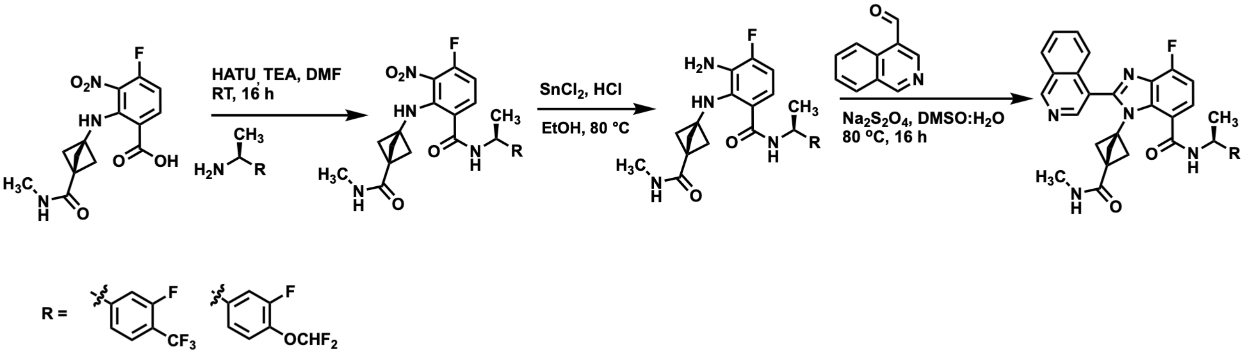


***Scheme 9c. Synthesis of final benzimidazole analogues based on SAR study (part 2)***

***tert*-Butyl (*S*)-(1-(3-fluoro-4-hydroxyphenyl)ethyl)carbamate:**

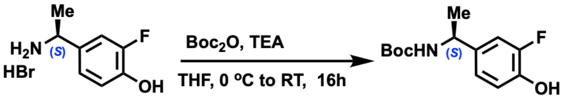


To a solution of (*S*)-4-(1-aminoethyl)-2-fluorophenol (842 mg, 5.43 mmol) in THF (27 mL) at 0 ºC was added triethylamine (1.13 mL, 8.14 mmol) followed by di-tert-butyl dicarbonate (1.54 g, 7.05 mmol). The mixture was warmed to room temperature and stirred for 16h. The reaction was quenched with water and extracted with EtOAc (3 X 100 mL).The combined organic layers were dried over $Na_2SO_4$ and concentrated in vacuum to afford *tert*-butyl (*S*)-(1-(3-fluoro-4-hydroxyphenyl)ethyl)carbamate (1.22 g, 88%) as a white solid.

**$^1H$ NMR (400 MHz, $CDCl_3$):** δ 7.15 (t, *J* = 8.0 Hz, 1H), 7.12 – 7.03 (m, 2H), 4.78 (s, 1H), 1.55 (s, 9H), 1.52 (d, *J* = 8.5 Hz, 3H).

**$^{19}F$ NMR (376 MHz, $CDCl_3$):** δ -128.56 (1F).

##### *tert*-Butyl (*S*)-(1-(4-(difluoromethoxy)-3-fluorophenyl)ethyl)carbamate:

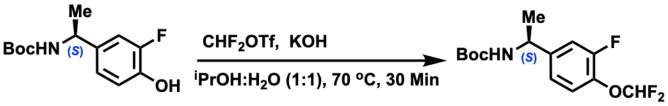


A solution of potassium hydroxide (426 mg, 7.60 mmol) in water (0.5 mL) was added dropwise to a solution of *tert*-butyl (S)-(1-(3-fluoro-4-hydroxyphenyl)ethyl)carbamate (50.0 mg, 0.190 mmol) in isopropanol (0.5 mL). The mixture was heated to 70°C and then difluoromethyl trifluoromethanesulfonate (0.075 mL, 0.590 mmol) was added in three portions and the mixture was stirred at 70°C for 30 min. After cooling, the mixture was diluted with water (1 mL) and acidified with 1M $KHSO_4$ until pH 3-4. The aqueous layer was extracted with EtOAc (3 X 30 mL), and the combined organic layers were washed with water (30 mL) and brine (30 mL). After drying over $Na_2SO_4$, the volatiles were evaporated under *vacuo* and was purified by column chromatography (cHex:EtOAc) to afford *tert*-butyl (*S*)-(1-(4-(difluoromethoxy)-3-fluorophenyl)ethyl)carbamate as a clear oil (16 mg, 27%).

**$^{1}H$ NMR (400 MHz, $CDCl_3$):** δ 7.18 (t, *J* = 8.1 Hz, 1H), 7.14 – 7.00 (m, 2H), 6.52 (t, *J* = 73.6 Hz, 1H), 4.78 (s, 2H), 1.46 – 1.37 (m, 12H).

**$^{19}F$ NMR (376 MHz, $CDCl_3$):** δ -81.52 (d, *J* = 73.6 Hz); -129.62 (1F).

##### (*S*)-1-(4-(Difluoromethoxy)-3-fluorophenyl)ethan-1-amine hydrochloride:

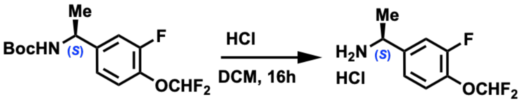


A 4M solution of HCl (490 mL,1.97 mmol) in dioxane was slowly added dropwise to a solution of *tert*-butyl (*S*)-(1-(4-(difluoromethoxy)-3-fluorophenyl)ethyl)carbamate (66.7 mg, 0.197 mmol) in DCM (0.2 M). The mixture was stirred at room temperature for 16h then evaporated. The residue was triturated with diethyl ether to afford (*S*)-1-(4-(difluoromethoxy)-3-fluorophenyl)ethan-1-amine hydrochloride as white solid (43.0 mg, 91%).

**$^{1}H$ NMR (400 MHz, Methanol-$d_4$):** δ 7.36 – 7.26 (m, 2H), 7.25 – 7.18 (m, 1H), 6.79 (t, *J* = 73.1 Hz, 1H), 4.40 (q, *J* = 6.9 Hz, 1H), 1.53 (d, *J* = 6.9 Hz, 3H).

**$^{19}F$ NMR (376 MHz, Methanol-$d_4$):** δ -84.28 (d, *J* = 69.3 Hz); -130.53 (1F).

##### (*S*)-3-((6-((1-(4-(Difluoromethoxy)-3-fluorophenyl)ethyl)carbamoyl)-3-fluoro-2-nitrophenyl)amino)-*N*-methylbicyclo[1.1.1]pentane-1-carboxamide:

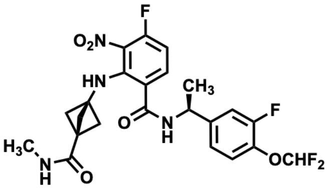


**Synthesized using General Experimental Procedure for Amide Coupling (C),** yellow oil (78.0 mg, 81%).

**$^1H$ NMR (400 MHz, $CDCl_3$):** δ 8.50 (d, $J$ = 7.2 Hz, 1H), 8.19 – 8.02 (m, 1H), 7.28 – 7.08 (m, 3H), 7.03 (t, $J$ = 8.9 Hz, 1H), 6.55 (t, $J$ = 74.5 Hz, 1H), 5.89 (s, 1H), 5.51 (s, 1H), 5.28 – 5.16 (m, 1H), 2.73 (d, $J$ = 4.9 Hz, 3H), 1.90 (s, 6H), 1.56 (d, $J$ = 7.0 Hz, 3H).

**$^{19}F$ NMR (376 MHz, $CDCl_3$):** δ -81.74 (d, $J$ = 69.1 Hz); -114.44 (1F); -128.74 (1F).

**LRMS-ESI (*m/z*):** $[M+H]^+$ 511.10; $[M-H]^-$ 509.20.

##### (*S*)-3-((2-Amino-6-((1-(4-(difluoromethoxy)-3-fluorophenyl)ethyl)carbamoyl)-3-fluorophenyl)amino)-*N*-methylbicyclo[1.1.1]pentane-1-carboxamide:

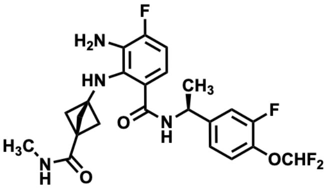


**Synthesized using General Experimental Procedure for Reduction of Nitro to Amine using $SnCl_2$,** white solid (31.0 mg, 84%).

**$^1H$ NMR (400 MHz, Methanol-$d_4$):** δ 7.38 – 7.17 (m, 3H), 7.01 – 6.90 (m, 1H), 6.89 – 6.57 (m, 2H), 5.13 (q, $J$ = 6.9 Hz, 1H), 2.67 (s, 3H), 1.86 (s, 6H), 1.54 (d, $J$ = 7.0 Hz, 3H).

**$^{19}F$ NMR (376 MHz, Methanol-$d_4$):** δ -83.66 (d, $J$ = 70.5 Hz); -130.49 (1F); -132.17 (1F).

**LRMS-ESI (*m/z*):** $[M+H]^+$ 481.05; $[M-H]^-$ 479.10.

##### (*S*)-*N*-(1-(4-(Difluoromethoxy)-3-fluorophenyl)ethyl)-4-fluoro-2-(isoquinolin-4-yl)-1-(3-(methylcarbamoyl)bicyclo[1.1.1]pentan-1-yl)-1*H*-benzo[*d*]imidazole-7-carboxamide:

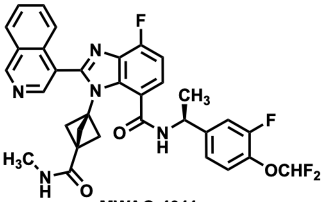


**MWAC-4011**

**Synthesized using General Experimental Procedure for Cyclization to form Benzimidazole using Acidic Condition (G),** white powder (4.0 mg, 9%).

**$^1H$ NMR (400 MHz, DMSO-$d_6$):** δ 9.57 (s, 1H), 9.36 (d, $J$ = 7.8 Hz, 1H), 8.70 (s, 1H), 8.33 (d, $J$ = 8.1 Hz, 1H), 7.89 (t, $J$ = 7.5 Hz, 1H), 7.82 (t, $J$ = 7.4 Hz, 1H), 7.70 (dd, $J$ = 23.7, 8.2 Hz, 1H), 7.54 – 7.44 (m, 3H), 7.33 (s, 2H), 7.30 – 7.23 (m, 1H), 7.21 (t, $J$ = 73.4 Hz, 1H), 5.19 – 5.10 (m, 1H), 2.39 (d, $J$ = 4.5 Hz, 3H), 1.99 – 1.83 (m, 6H), 1.50 (d, $J$ = 7.0 Hz, 3H).

**$^{13}C$ NMR (126 MHz, DMSO-$d_6$):** δ 167.7, 155.1, 153.1, 152.2, 145.1, 144.3, 144.3, 135.6, 134.6, 133.1, 133.0, 132.5, 128.8, 127.9, 125.2, 124.4, 123.4, 122.5, 120.8, 119.5, 116.9, 115.2, 114.4, 108.3, 54.8, 50.3, 48.5, 40.6, 35.9, 35.8, 25.7, 22.6, 22.6.

**$^{19}F$ NMR (376 MHz, DMSO-$d_6$):** δ -81.75 (d, $J$ = 58.4 Hz); -125.73 (1F); -131.02 (1F).

**LRMS-ESI (*m/z*):** $[M+H]^+$ 618.20.

##### (*S*)-3-((3-Fluoro-6-((1-(3-fluoro-4-(trifluoromethyl)phenyl)ethyl)carbamoyl)-2-nitrophenyl)amino)-*N*-methylbicyclo[1.1.1]pentane-1-carboxamide:

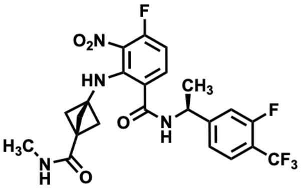


**Synthesized using General Experimental Procedure for Amide Coupling (C),** yellow oil (102 mg, 84%).

**$^{1}H$ NMR (400 MHz, Methanol-$d_4$):** δ 7.98 (s, 1H), 7.83 (dd, *J* = 8.8, 6.0 Hz, 1H), 7.67 (t, *J* = 7.9 Hz, 1H), 7.41 – 7.33 (m, 2H), 7.04 (t, *J* = 9.1 Hz, 1H), 5.20 (q, *J* = 7.0 Hz, 1H), 2.67 (s, 3H), 1.98 (s, 6H), 1.57 (d, *J* = 7.1 Hz, 3H).

**$^{19}F$ NMR (376 MHz, Methanol-$d_4$):** δ -62.62 (3F); -116.52 (1F) ; -120.07 (1F).

**LRMS-ESI (*m/z*):** $[M+H]^{+}$ 513.10; $[M-H]^{-}$ 511.20.

##### (*S*)-3-((2-Amino-3-fluoro-6-((1-(3-fluoro-4-(trifluoromethyl)phenyl)ethyl)carbamoyl)phenyl)amino)-*N*-methylbicyclo[1.1.1]pentane-1-carboxamide:

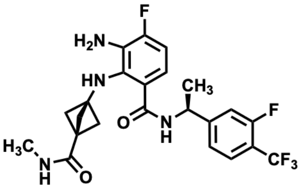


**Synthesized using General Experimental Procedure for Reduction of Nitro to Amine using $SnCl_2$,** white solid (95 mg, 99%).

**$^{1}H$ NMR (400 MHz, Methanol-$d_4$):** δ 7.66 (t, *J* = 7.9 Hz, 1H), 7.45 – 7.34 (m, 2H), 6.96 (dd, *J* = 8.6, 5.9 Hz, 1H), 6.85 (dd, *J* = 10.3, 8.6 Hz, 1H), 5.19 (q, *J* = 7.1 Hz, 1H), 2.67 (s, 3H), 1.88 (s, 6H), 1.56 (d, *J* = 7.1 Hz, 3H).

**$^{19}F$ NMR (376 MHz, Methanol-$d_4$):** δ -62.63 (3F); -116.67 (1F) ; -130.37 (1F).

**LRMS-ESI (*m/z*):** $[M+H]^{+}$ 483.00; $[M-H]^{-}$ 481.20.

##### (*S*)-4-Fluoro-*N*-(1-(3-fluoro-4-(trifluoromethyl)phenyl)ethyl)-2-(isoquinolin-4-yl)-1-(3-(methylcarbamoyl)bicyclo[1.1.1]pentan-1-yl)-1*H*-benzo[*d*]imidazole-7-carboxamide:

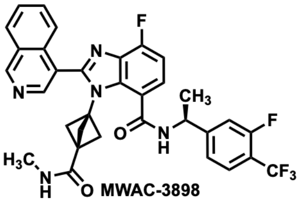


**MWAC-3898**

**Synthesized using General Experimental Procedure for Cyclization to form Benzimidazole using Acidic Condition (G),** white powder (12.0 mg, 18%).

**$^{1}H$ NMR (400 MHz, DMSO-$d_6$):** δ 9.50 (s, 1H), 9.38 (d, *J* = 7.6 Hz, 1H), 8.64 (s, 1H), 8.26 (d, *J* = 8.1 Hz, 1H), 7.82 (t, *J* = 7.6 Hz, 1H), 7.76 (dd, *J* = 8.2, 7.0 Hz, 1H), 7.72 – 7.58 (m, 2H), 7.52 (dd, *J* = 12.3, 3.7 Hz, 1H), 7.49 – 7.37 (m, 3H), 7.21 (dd, *J* = 9.9, 8.3 Hz, 1H), 5.19 – 5.11 (m, 1H), 2.32 (d, *J* = 4.6 Hz, 3H), 1.95 – 1.80 (m, 6H), 1.45 (d, *J* = 7.0 Hz, 3H).

**$^{13}C$ NMR (126 MHz, DMSO-$d_6$):** δ 167.6, 167.5, 167.5, 167.4, 155.1, 153.2, 135.7, 134.6, 133.0, 132.5, 132.5, 128.8, 128.8, 128.0, 127.9, 127.9, 124.5, 123.4, 123.1, 123.1, 116.6, 116.5, 115.3, 115.1, 108.3, 108.1, 54.8, 50.3, 48.9, 25.6, 22.4, 1.6.

**$^{19}F$ NMR (376 MHz, DMSO-$d_6$):** δ -59.75 (3F), -115.76 (1F); -125.58 (1F).

**LRMS-ESI (*m/z*):** $[M+H]^{+}$ 620.10; $[M-H]^{-}$ 618.30.

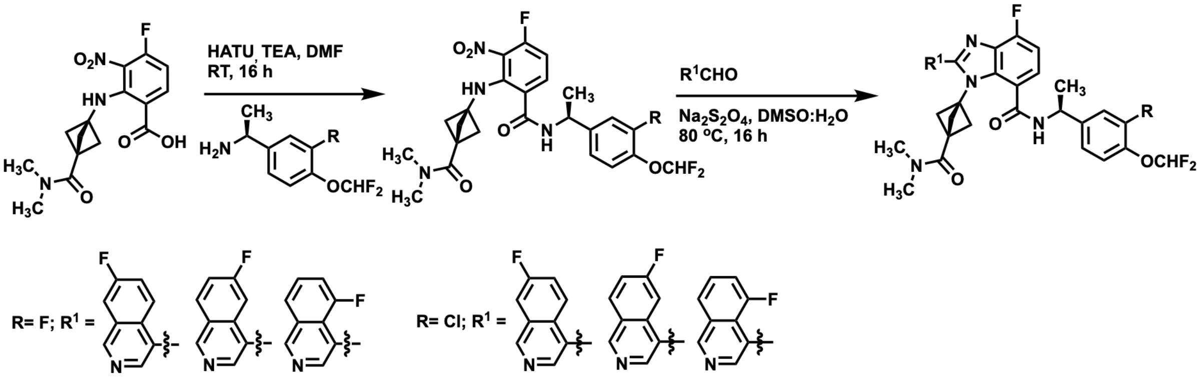


***Scheme 9d. Synthesis of final benzimidazole analogues based on SAR study (part 3)***

**(*S*)-*N*-(1-(4-(Difluoromethoxy)-3-fluorophenyl)ethyl)-1-(3-(dimethylcarbamoyl)bicyclo[1.1.1]pentan-1-yl)-4-fluoro-2-(7-fluoroisoquinolin-4-yl)-1*H*-benzo[*d*]imidazole-7-carboxamide:**

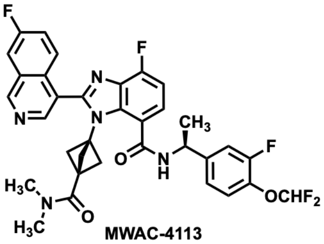


**MWAC-4113**

**Synthesized using General Experimental Procedure for Reduction and Cyclization to form Benzimidazole (B),** white powder (27.0 mg, 41%)

**$^1H$ NMR (400 MHz, DMSO-$d_6$):** δ 9.56 (s, 1H), 9.40 (d, *J* = 7.6 Hz, 1H), 8.71 (s, 1H), 8.15 (d, *J* = 8.7 Hz, 1H), 7.82 (d, *J* = 5.9 Hz, 2H), 7.53 – 7.43 (m, 2H), 7.33 (d, *J* = 4.0 Hz, 2H), 7.29 (dd, *J* = 9.8, 8.4 Hz, 1H), 7.21 (t, *J* = 73.4 Hz, 1H), 5.16 (app pent, *J* = 6.9 Hz, 1H), 2.71 – 2.62 (m, 6H), 2.12 – 1.95 (m, 6H), 1.49 (d, *J* = 7.0 Hz, 3H).

**$^{13}C$ NMR (126 MHz, DMSO-$d_6$):** δ 167.3, 166.6, 159.7, 155.8, 154.7, 154.6, 154.5, 153.3, 152.7, 152.2, 144.7, 144.7, 133.0, 128.9, 128.1, 128.0, 125.3, 123.3, 122.6, 120.7, 119.4, 116.8, 115.4, 115.2, 70.3, 70.2, 55.9, 51.4, 48.5, 48.5, 36.9, 36.5, 35.7, 23.0, 22.9.

**$^{19}F$ NMR (376 MHz, DMSO-$d_6$):** δ -82.00 (d, *J* = 74.1 Hz, 2F); -110.20 (1F); -125.49 (1F); -130.96 (1F).

**LRMS-ESI (*m/z*):** $[M+H]^+$ 650.6; $[M-H]^-$ 648.2.

**(*S*)-*N*-(1-(4-(Difluoromethoxy)-3-fluorophenyl)ethyl)-1-(3-(dimethylcarbamoyl)bicyclo[1.1.1]pentan-1-yl)-4-fluoro-2-(6-fluoroisoquinolin-4-yl)-1*H*-benzo[*d*]imidazole-7-carboxamide:**

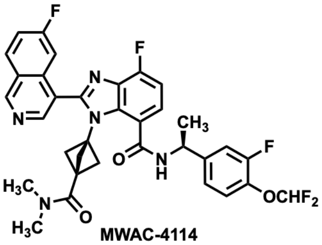


**MWAC-4114**

**Synthesized using General Experimental Procedure for Reduction and Cyclization to form Benzimidazole (B),** white powder (32.0 mg, 49%).

**$^1H$ NMR (400 MHz, DMSO-$d_6$):** δ 9.58 (s, 1H), 9.40 (d, *J* = 8.0 Hz, 1H), 8.73 (s, 1H), 8.46 (dd, *J* = 9.0, 5.8 Hz, 1H), 7.76 (td, *J* = 8.8, 2.4 Hz, 1H), 7.53 – 7.44 (m, 3H), 7.35 – 7.26 (m, 3H), 7.21 (t, *J* = 73.4 Hz, 1H), 5.16 (q, *J* = 6.7 Hz, 1H), 2.75 – 2.61 (m, 6H), 2.22 – 1.96 (m, 6H), 1.49 (d, *J* = 7.0 Hz, 3H).

**$^{13}C$ NMR (126 MHz, DMSO-$d_6$):** δ 167.3, 166.6, 165.2, 162.7, 155.9, 154.8, 154.7, 153.3, 152.7, 152.2, 146.1, 137.0, 136.9, 135.8, 133.2, 132.8, 125.4, 123.1, 123.0, 122.6, 120.7, 119.4, 119.4, 119.1, 116.8, 115.4, 114.2, 108.5, 108.3, 108.2, 70.2, 55.9, 51.4, 48.6, 36.5, 35.7, 29.5, 27.0, 24.9, 23.0, 22.8.

**$^{19}F$ NMR (376 MHz, DMSO-$d_6$):** δ -82.00 (d, *J* = 73.3 Hz, 2F); -104.16 (1F); -125.49 (1F); -130.98 (1F).

**LRMS-ESI (*m/z*):** $[M+H]^+$ 650.2; $[M-H]^-$ 648.2.

##### (*S*)-*N*-(1-(4-(Difluoromethoxy)-3-fluorophenyl)ethyl)-1-(3-(dimethylcarbamoyl)bicyclo[1.1.1]pentan-1-yl)-4-fluoro-2-(5-fluoroisoquinolin-4-yl)-1*H*-benzo[*d*]imidazole-7-carboxamide:

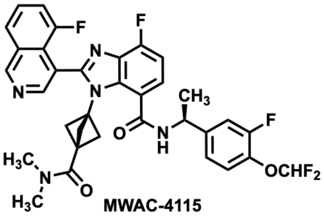


MWAC-4115

**Synthesized using General Experimental Procedure for Reduction and Cyclization to form Benzimidazole (B),** white powder (25.0 mg, 38%).

**$^{1}H$ NMR (400 MHz, DMSO-$d_6$):** δ 9.66 (t, *J* = 2.4 Hz, 1H), 9.43 (t, *J* = 7.8 Hz, 1H), 8.72 (d, *J* = 1.3 Hz, 1H), 8.26 – 8.18 (m, 1H), 7.89 – 7.79 (m, 1H), 7.70 (dd, *J* = 12.0, 7.7 Hz, 1H), 7.56 – 7.47 (m, 1H), 7.44 – 7.39 (m, 1H), 7.37 – 7.32 (m, 2H), 7.26 (dd, *J* = 9.8, 8.4 Hz, 1H), 7.23 – 7.20 (m, 1H), 5.15 (h, *J* = 7.1 Hz, 1H), 2.76 – 2.62 (m, 6H), 2.18 – 1.99 (m, 6H), 1.49 (dd, *J* = 7.0, 4.0 Hz, 3H).

**$^{13}C$ NMR (126 MHz, DMSO-$d_6$):** δ 167.6, 166.7, 166.6, 157.8, 155.6, 155.2, 155.0, 154.7, 153.1, 153.0, 152.9, 152.2, 136.8, 134.5, 132.7, 129.5, 129.1, 125.5, 124.9, 123.2, 123.2, 119.2, 117.4, 116.8, 116.8, 115.2, 114.2, 107.9, 70.2, 55.9, 50.9, 48.5, 36.9, 36.9, 36.4, 36.4, 35.7, 35.6, 23.1, 22.9.

**$^{19}F$ NMR (376 MHz, DMSO-$d_6$):** δ -82.01 (d, *J* = 73.3 Hz, 2F); -116.95 (1F); -126.24 (1F); -130.08 (1F)

**LRMS-ESI (*m/z*):** $[M+H]^+$ 650.2; $[M-H]^-$ 648.2.

##### (*S*)-*N*-(1-(3-Chloro-4-(difluoromethoxy)phenyl)ethyl)-1-(3-(dimethylcarbamoyl)bicyclo[1.1.1]pentan-1-yl)-4-fluoro-2-(7-fluoroisoquinolin-4-yl)-1*H*-benzo[*d*]imidazole-7-carboxamide:

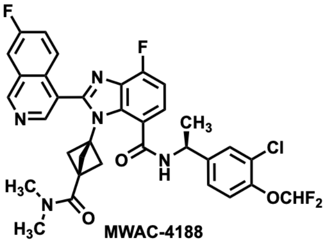


MWAC-4188

**Synthesized using General Experimental Procedure for Reduction and Cyclization to form Benzimidazole (B),** white powder (25.0 mg, 55%).

**$^{1}H$ NMR (400 MHz, DMSO-$d_6$):** δ 9.55 (s, 1H), 9.41 (d, *J* = 8.0 Hz, 1H), 8.71 (s, 1H), 8.15 (d, *J* = 8.9 Hz, 1H), 7.89 – 7.78 (m, 2H), 7.69 (s, 1H), 7.54 – 7.45 (m, 2H), 7.36 – 7.31 (m, 1H), 7.31 – 7.27 (m, 1H), 7.15 (t, *J* = 73.3 Hz, 1H), 5.15 (app pent, *J* = 6.8 Hz, 1H), 2.69 – 2.62 (m, 6H), 2.19 – 1.96 (m, 6H), 1.50 (d, *J* = 7.0 Hz, 3H).

**$^{13}C$ NMR (126 MHz, DMSO-$d_6$):** δ 166.8, 166.1, 161.7, 160.9, 159.2, 155.4, 154.1, 154.0, 152.8, 152.3, 152.2, 145.3, 145.3, 145.3, 144.2, 144.2, 143.2, 132.7, 132.5, 131.3, 131.2, 129.7, 128.3, 127.5, 126.4, 124.9, 124.8, 124.2, 122.8, 122.6, 122.3, 120.6, 120.2, 120.2, 119.0, 116.4, 113.8, 111.6, 111.4, 107.9, 107.7, 55.4, 50.9, 48.0, 36.4, 36.0, 36.0, 35.2, 28.0, 22.5, 22.5.

**$^{19}F$ NMR (376 MHz, DMSO-$d_6$):** δ -82.01 (d, *J* = 73.2 Hz, 2F); -110.19 (1F); -125.44 (1F).

**LRMS-ESI (*m/z*):** $[M+H]^+$ 666.2; $[M-H]^-$ 664.2.

##### (*S*)-*N*-(1-(3-Chloro-4-(difluoromethoxy)phenyl)ethyl)-1-(3-(dimethylcarbamoyl)bicyclo[1.1.1]pentan-1-yl)-4-fluoro-2-(6-fluoroisoquinolin-4-yl)-1*H*-benzo[*d*]imidazole-7-carboxamide:

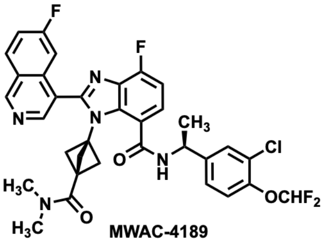


MWAC-4189

**Synthesized using General Experimental Procedure for Reduction and Cyclization to form Benzimidazole (B),** white powder (27.0 mg, 59%).

**$^{1}H$ NMR (400 MHz, DMSO-$d_6$):** δ 9.58 (s, 1H), 9.42 (d, *J* = 7.8 Hz, 1H), 8.73 (d, *J* = 6.0 Hz, 1H), 8.58 – 8.41 (m, 2H), 7.82 – 7.72 (m, 1H), 7.68 (s, 1H), 7.49 (d, *J* = 9.1 Hz, 2H), 7.39 – 7.28 (m, 2H), 7.24 (t, *J* = 73.2 Hz, 1H), 5.30 – 4.96 (m, 1H), 2.84 – 2.60 (m, 6H), 2.13 – 1.93 (m, 6H), 1.49 (d, *J* = 6.8 Hz, 3H).

**$^{13}C$ NMR (126 MHz, DMSO-$d_6$):** δ 166.8, 166.1, 164.7, 162.2, 162.0, 155.4, 154.4, 152.9, 152.3, 145.7, 145.6, 145.3, 143.3, 143.2, 135.4, 135.3, 132.7, 132.6, 132.3, 132.2, 128.4, 128.3, 126.5, 126.4, 124.9, 124.2, 122.6, 122.5, 120.6, 120.3, 119.0, 118.9, 118.6, 116.4, 113.8, 107.9, 55.4, 50.9, 48.0, 36.4, 36.4, 36.1, 36.0, 35.2, 22.6, 22.4.

**$^{19}F$ NMR (376 MHz, DMSO-$d_6$):** δ -81.99 (d, *J* = 73.2 Hz, 2F); -104.13 (1F); -125.45 (1F).

**LRMS-ESI (*m/z*):** $[M+H]^+$ 666.2.

##### (*S*)-*N*-(1-(3-Chloro-4-(difluoromethoxy)phenyl)ethyl)-1-(3-(dimethylcarbamoyl)bicyclo[1.1.1]pentan-1-yl)-4-fluoro-2-(5-fluoroisoquinolin-4-yl)-1*H*-benzo[*d*]imidazole-7-carboxamide:

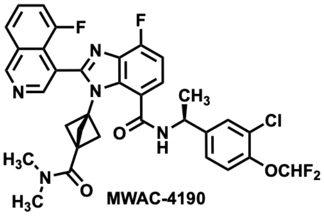


MWAC-4190

**Synthesized using General Experimental Procedure for Reduction and Cyclization to form Benzimidazole (B),** white powder (13.0 mg, 32%).

**$^{1}H$ NMR (400 MHz, DMSO-$d_6$):** *atropisomers observed* δ 9.65 (t, *J* = 2.5 Hz, 1H), 9.43 (dd, *J* = 8.2, 6.8 Hz, 1H), 8.71 (d, *J* = 1.1 Hz, 1H), 8.21 (dd, *J* = 8.3, 2.2 Hz, 1H), 7.89 – 7.80 (m, 1H), 7.74 – 7.64 (m, 2H), 7.54 – 7.45 (m, 1H), 7.44 – 7.37 (m, 1H), 7.34 (t, *J* = 8.9 Hz, 1H), 7.29 – 7.22 (m, 2H), 5.24 – 5.06 (m, 1H), 2.69 (*atro-1*, s, 1.5H), 2.64 (*atro-1*, s, 1.5H), 2.64 (*atro-2*, s, 1.5H), 2.63 (*atro-2*, s, 1.5H), 2.15 – 1.95 (m, 6H), 1.48 (dd, *J* = 7.0, 3.9 Hz, 3H).

**$^{13}C$ NMR (126 MHz, DMSO-$d_6$):** δ 167.1, 166.1, 157.3, 155.1, 154.8, 154.5, 152.6, 152.5, 145.5, 145.3, 143.3, 143.3, 132.2, 132.0, 129.0, 128.9, 128.6, 128.3, 126.4, 126.3, 125.0, 125.0, 124.5, 124.2, 120.7, 120.6, 120.0, 120.0, 119.0, 118.7, 116.9, 116.7, 116.4, 113.8, 107.4, 107.3, 69.7, 55.5, 55.4, 50.5, 50.4, 47.9, 36.5, 36.4, 36.0, 35.9, 35.2, 35.2, 22.6, 22.5.

**$^{19}F$ NMR (376 MHz, DMSO-$d_6$):** δ -82.01 (d, *J* = 73.4 Hz, 2F); -116.94 (1F); -126.20 (1F).

**LRMS-ESI (*m/z*):** $[M+H]^+$ 666.2; $[M-H]^-$ 664.1.

### 13. HPLC Chromatogram:

#### Chromatogram

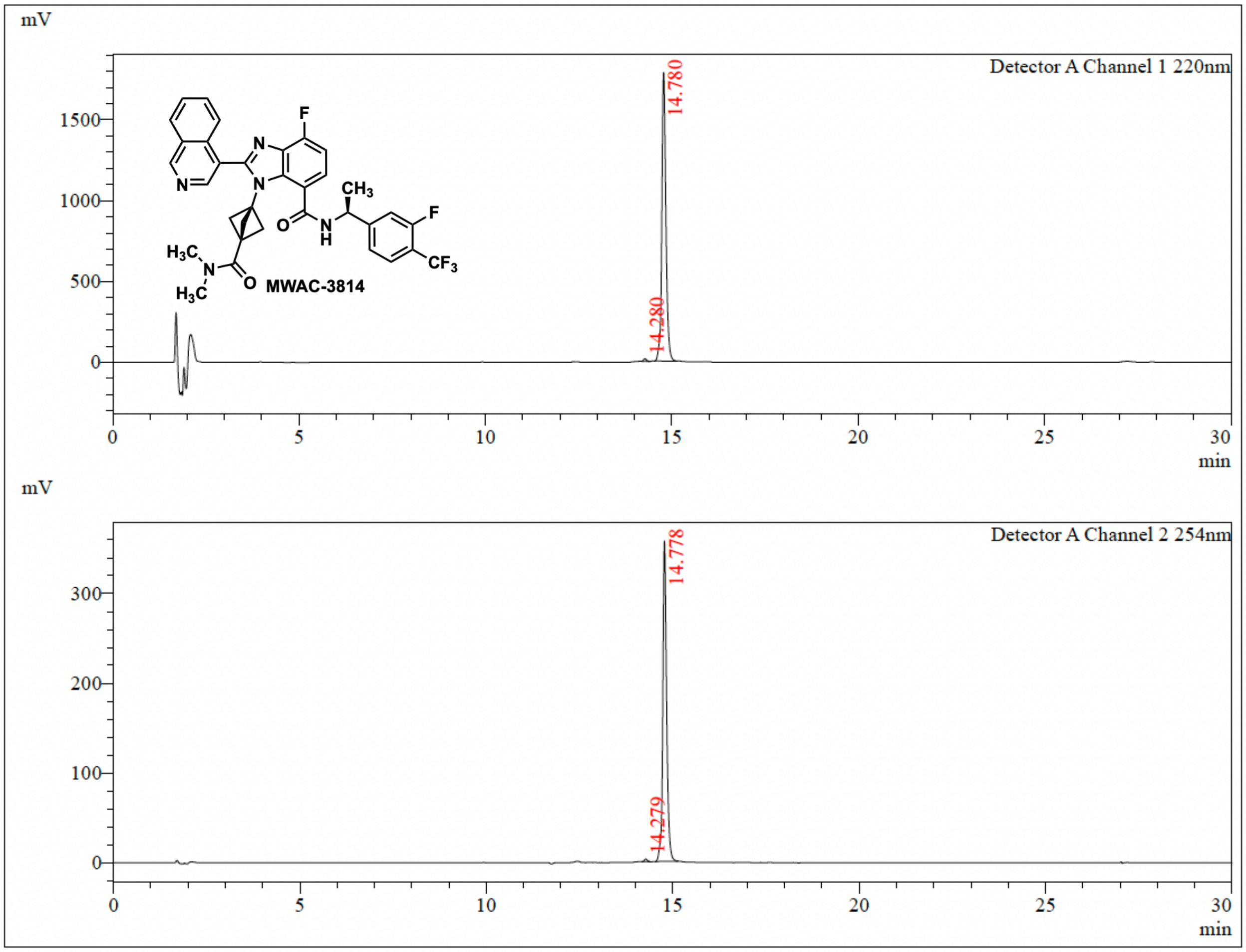


#### Peak Table

Detector A Channel 1 220nm

| Peak# | Ret. Time | Area | Height | Area% | Height% | Resolution(USP) |
|---|---|---|---|---|---|---|
| 1 | 14.280 | 97665 | 17221 | 0.706 | 0.955 | -- |
| 2 | 14.780 | 13728989 | 1786856 | 99.294 | 99.045 | 2.722 |
| Total | | 13826654 | 1804077 | 100.000 | 100.000 | |

Detector A Channel 2 254nm

| Peak# | Ret. Time | Area | Height | Area% | Height% | Resolution(USP) |
|---|---|---|---|---|---|---|
| 1 | 14.279 | 16719 | 3022 | 0.645 | 0.839 | -- |
| 2 | 14.778 | 2574061 | 357252 | 99.355 | 99.161 | 2.825 |
| Total | | 2590780 | 360274 | 100.000 | 100.000 | |

### Chromatogram

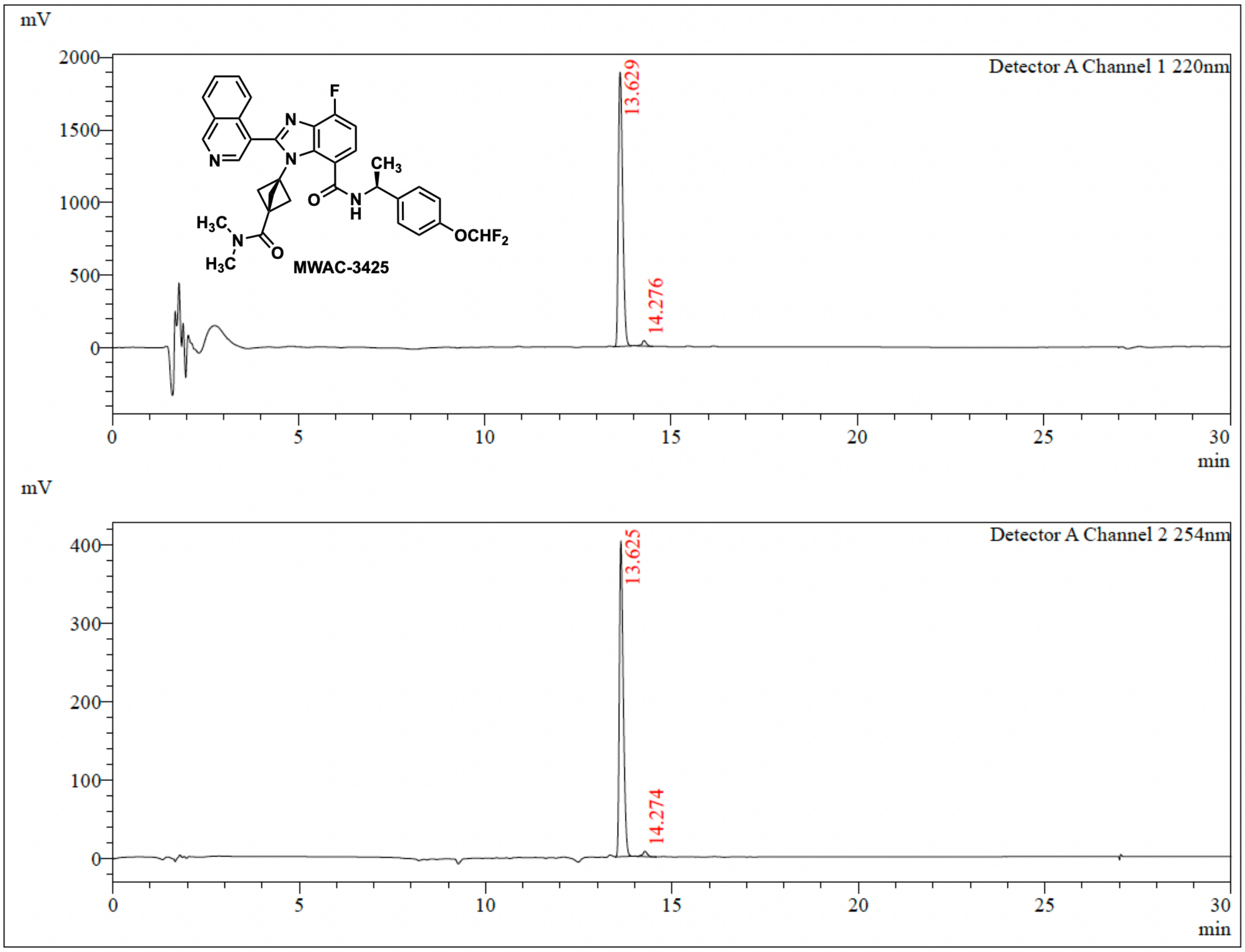


### Peak Table

Detector A Channel 1 220nm

| Peak# | Ret. Time | Area | Height | Area% | Height% | Resolution(USP) |
| --- | --- | --- | --- | --- | --- | --- |
| 1 | 13.629 | 15419720 | 1886706 | 97.911 | 97.939 | -- |
| 2 | 14.276 | 328971 | 39696 | 2.089 | 2.061 | 2.916 |
| Total | | 15748692 | 1926402 | 100.000 | 100.000 | |

Detector A Channel 2 254nm

| Peak# | Ret. Time | Area | Height | Area% | Height% | Resolution(USP) |
| --- | --- | --- | --- | --- | --- | --- |
| 1 | 13.625 | 2968677 | 402678 | 98.095 | 98.346 | -- |
| 2 | 14.274 | 57665 | 6770 | 1.905 | 1.654 | 3.015 |
| Total | | 3026342 | 409448 | 100.000 | 100.000 | |

### Chromatogram

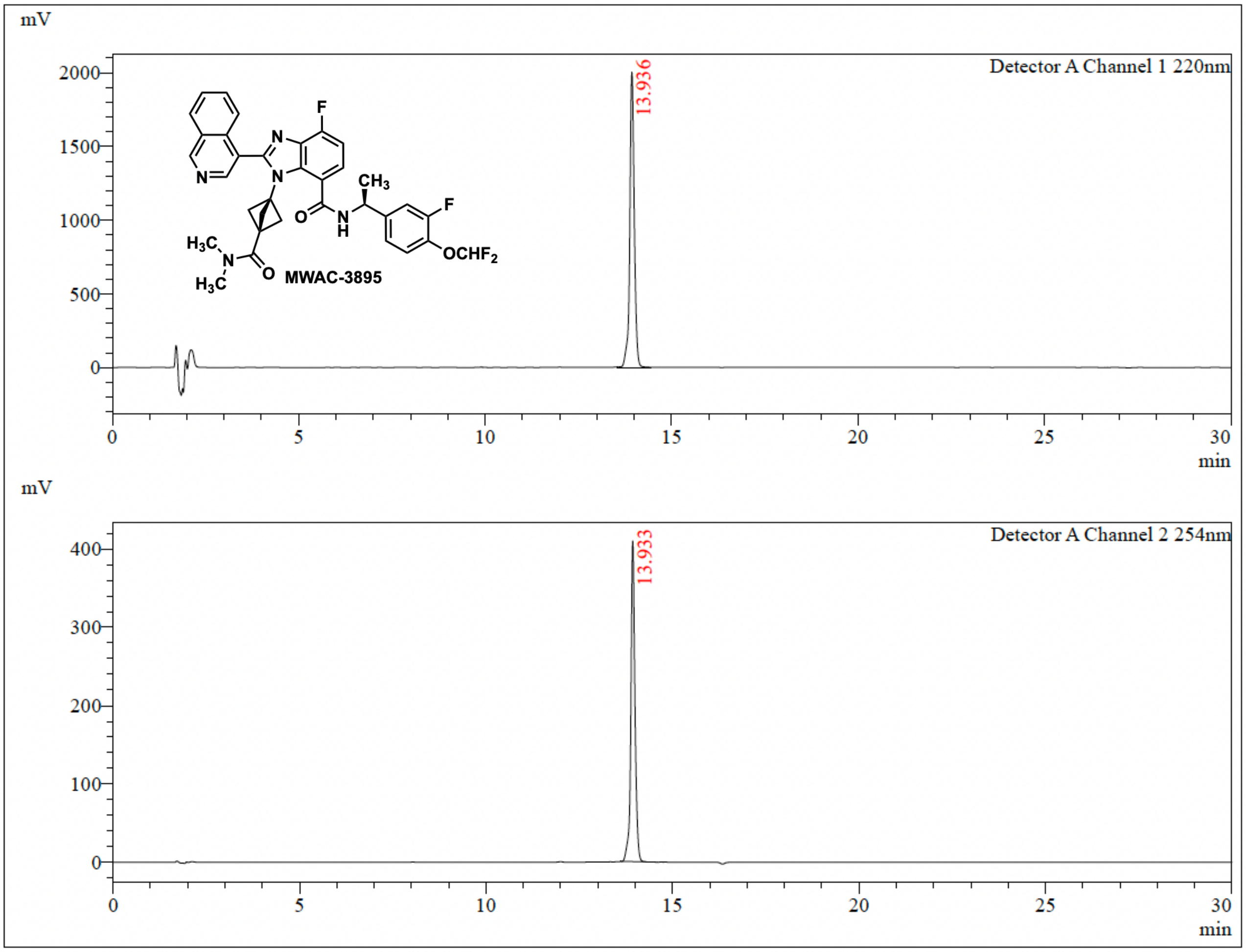


### Peak Table

Detector A Channel 1 220nm

| Peak# | Ret. Time | Area | Height | Area% | Height% | Resolution(USP) |
| --- | --- | --- | --- | --- | --- | --- |
| 1 | 13.936 | 16903596 | 2002480 | 100.000 | 100.000 | -- |
| Total | | 16903596 | 2002480 | 100.000 | 100.000 | |

Detector A Channel 2 254nm

| Peak# | Ret. Time | Area | Height | Area% | Height% | Resolution(USP) |
| --- | --- | --- | --- | --- | --- | --- |
| 1 | 13.933 | 3156139 | 409482 | 100.000 | 100.000 | -- |
| Total | | 3156139 | 409482 | 100.000 | 100.000 | |

### Chromatogram

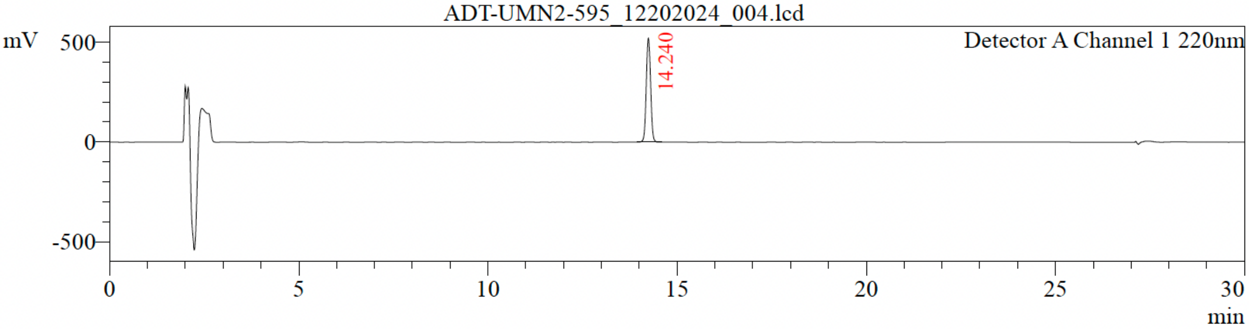


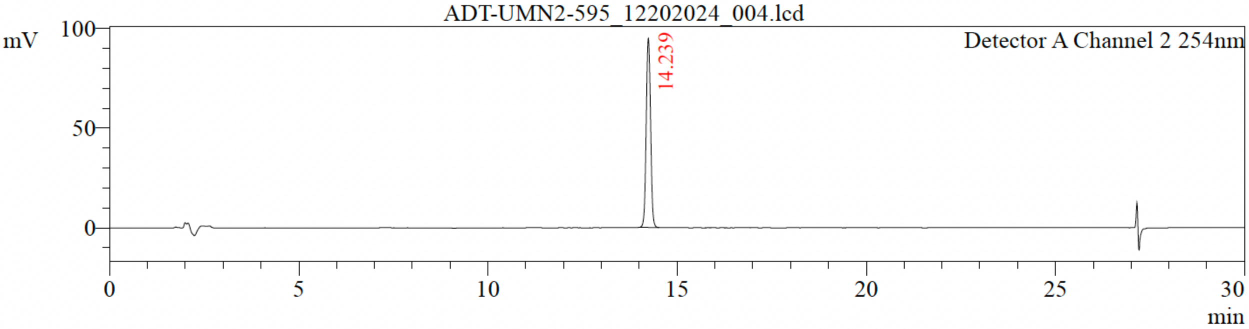


Detector A Channel 1 220nm

| Peak# | Ret. Time | Peak Start | Peak End | Area | Height | Area% | Height% | Resolution(USP) |
|---|---|---|---|---|---|---|---|---|
| 1 | 14.240 | 13.950 | 14.583 | 4119697 | 519369 | 100.000 | 100.000 | -- |
| Total | | | | 4119697 | 519369 | 100.000 | 100.000 | |

Detector A Channel 2 254nm

| Peak# | Ret. Time | Peak Start | Peak End | Area | Height | Area% | Height% | Resolution(USP) |
|---|---|---|---|---|---|---|---|---|
| 1 | 14.239 | 14.000 | 14.517 | 750878 | 94733 | 100.000 | 100.000 | -- |
| Total | | | | 750878 | 94733 | 100.000 | 100.000 | |

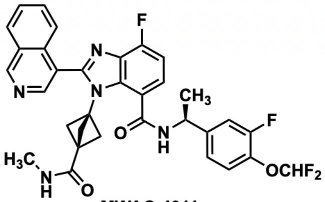


**MWAC-4011**

### Chromatogram

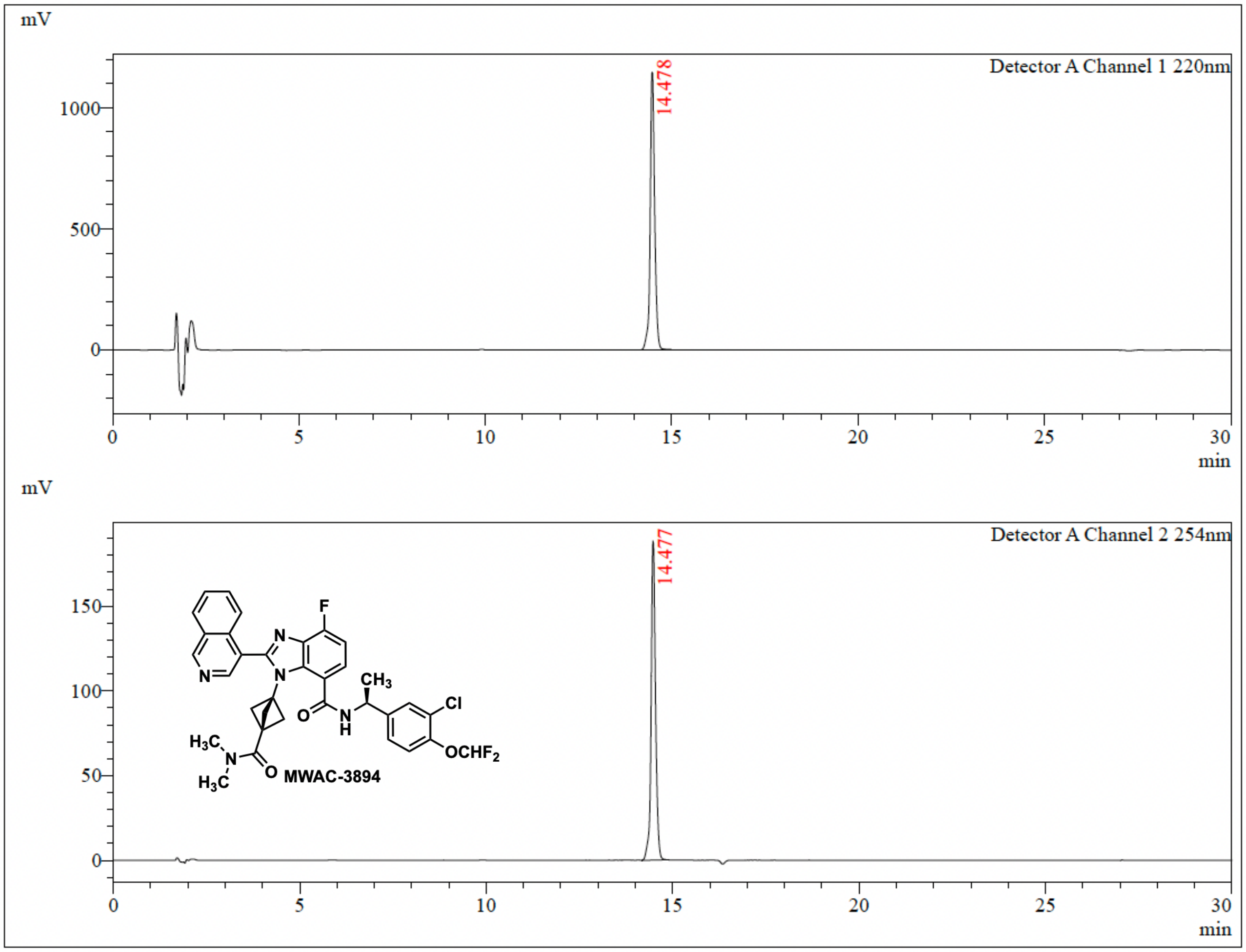


### Peak Table

Detector A Channel 1 220nm

| Peak# | Ret. Time | Area | Height | Area% | Height% | Resolution(USP) |
|---|---|---|---|---|---|---|
| 1 | 14.478 | 9082032 | 1146897 | 100.000 | 100.000 | -- |
| Total | | 9082032 | 1146897 | 100.000 | 100.000 | |

Detector A Channel 2 254nm

| Peak# | Ret. Time | Area | Height | Area% | Height% | Resolution(USP) |
|---|---|---|---|---|---|---|
| 1 | 14.477 | 1470770 | 188502 | 100.000 | 100.000 | -- |
| Total | | 1470770 | 188502 | 100.000 | 100.000 | |

### Chromatogram

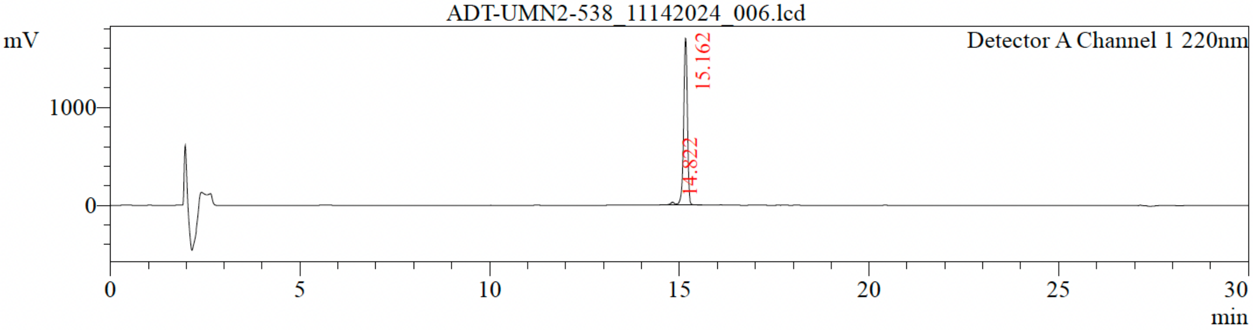


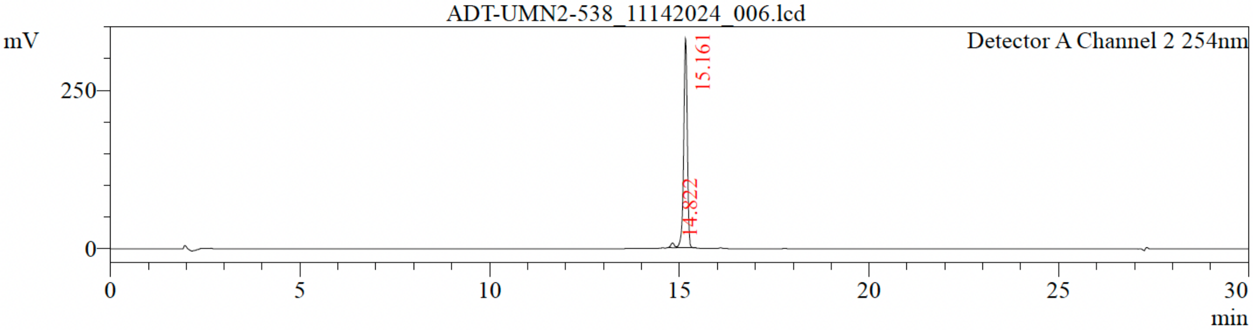


Detector A Channel 1 220nm

| Peak# | Ret. Time | Peak Start | Peak End | Area | Height | Area% | Height% | Resolution(USP) |
| --- | --- | --- | --- | --- | --- | --- | --- | --- |
| 1 | 14.822 | 14.633 | 14.925 | 243239 | 30044 | 2.075 | 1.737 | -- |
| 2 | 15.162 | 14.925 | 15.600 | 11479092 | 1699412 | 97.925 | 98.263 | 1.723 |
| Total | | | | 11722332 | 1729456 | 100.000 | 100.000 | |

Detector A Channel 2 254nm

| Peak# | Ret. Time | Peak Start | Peak End | Area | Height | Area% | Height% | Resolution(USP) |
| --- | --- | --- | --- | --- | --- | --- | --- | --- |
| 1 | 14.822 | 14.692 | 14.925 | 47162 | 7465 | 2.152 | 2.214 | -- |
| 2 | 15.161 | 14.925 | 15.433 | 2144129 | 329730 | 97.848 | 97.786 | 1.896 |
| Total | | | | 2191291 | 337195 | 100.000 | 100.000 | |

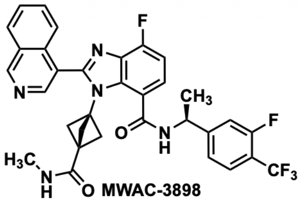


**MWAC-3898**

### Chromatogram

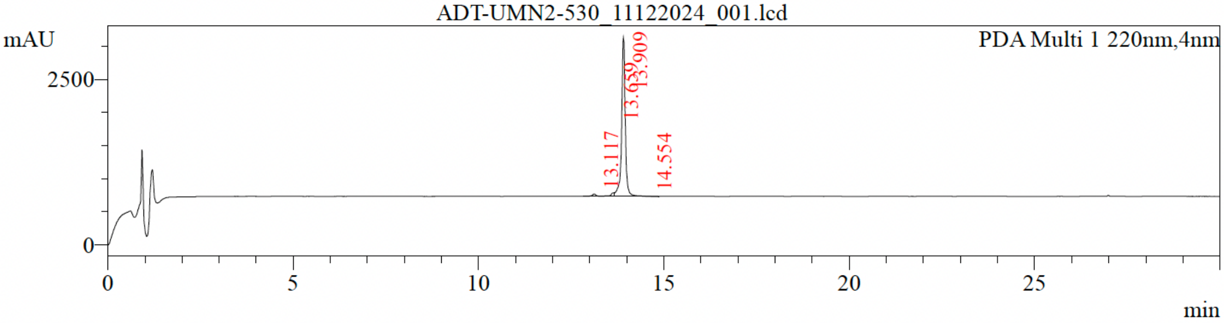


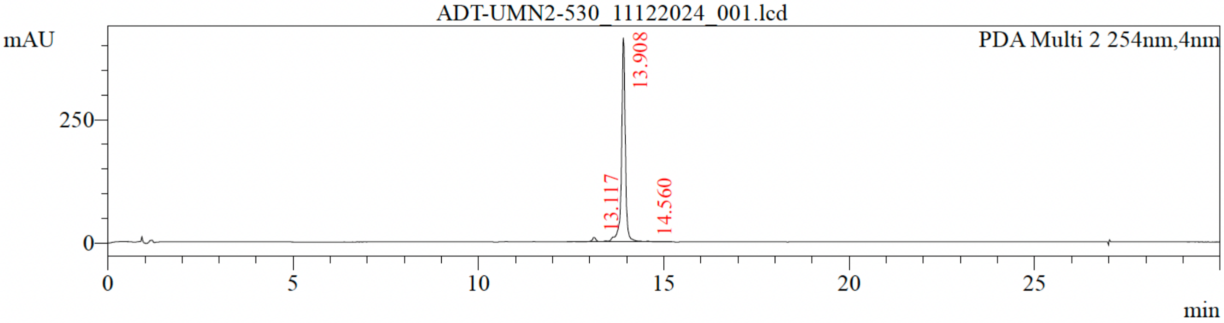


PDA Ch1 220nm

| Peak# | Ret. Time | Peak Start | Peak End | Area | Height | Area% | Height% | Resolution(USP) |
|---|---|---|---|---|---|---|---|---|
| 1 | 13.117 | 12.832 | 13.323 | 237450 | 33794 | 1.386 | 1.357 | -- |
| 2 | 13.659 | 13.323 | 13.664 | 346976 | 52295 | 2.025 | 2.100 | -- |
| 3 | 13.909 | 13.664 | 14.496 | 16503985 | 2400566 | 96.327 | 96.377 | -- |
| 4 | 14.554 | 14.496 | 14.869 | 44846 | 4142 | 0.262 | 0.166 | 2.013 |
| Total | | | | 17133258 | 2490798 | 100.000 | 100.000 | |

PDA Ch2 254nm

| Peak# | Ret. Time | Peak Start | Peak End | Area | Height | Area% | Height% | Resolution(USP) |
|---|---|---|---|---|---|---|---|---|
| 1 | 13.117 | 12.395 | 13.323 | 82265 | 9193 | 2.656 | 2.167 | -- |
| 2 | 13.908 | 13.323 | 14.475 | 3000324 | 413846 | 96.860 | 97.531 | 4.104 |
| 3 | 14.560 | 14.475 | 15.200 | 15008 | 1282 | 0.485 | 0.302 | 2.413 |
| Total | | | | 3097597 | 424321 | 100.000 | 100.000 | |

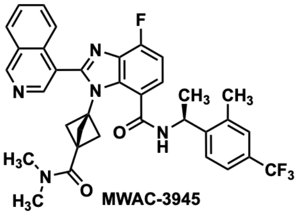


**MWAC-3945**

### Chromatogram

ADT-UMN2-667_2242025_006.lcd

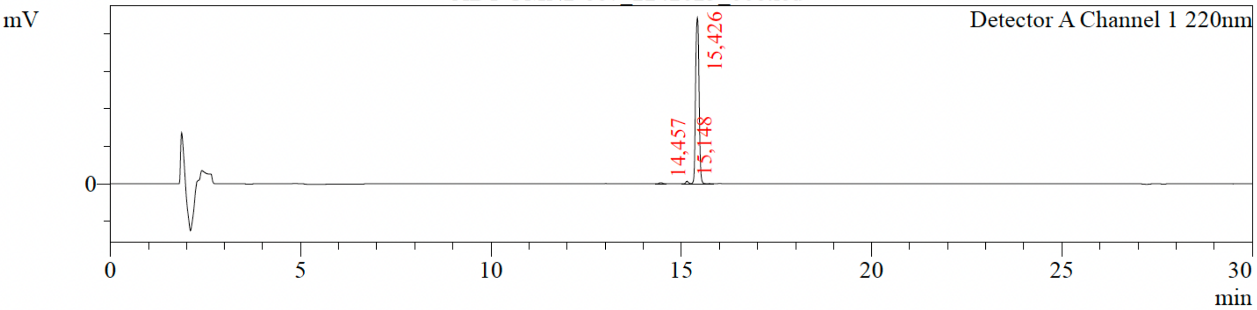


ADT-UMN2-667_2242025_006.lcd

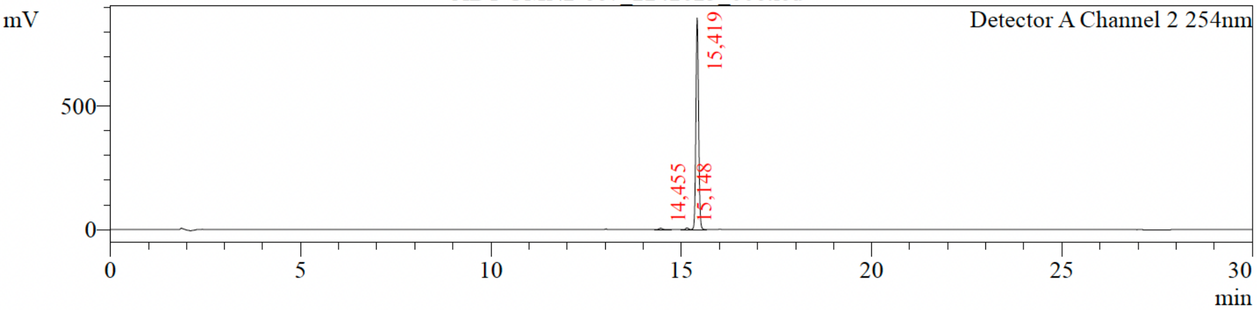


Detector A Channel 1 220nm

| Peak# | Ret. Time | Peak Start | Peak End | Area | Height | Area% | Height% | Resolution(USP) |
|---|---|---|---|---|---|---|---|---|
| 1 | 14,457 | 14,325 | 14,608 | 87818 | 14292 | 0,625 | 0,633 | -- |
| 2 | 15,148 | 15,025 | 15,258 | 162633 | 33077 | 1,157 | 1,464 | 4,336 |
| 3 | 15,426 | 15,258 | 15,842 | 13809853 | 2211476 | 98,219 | 97,903 | 1,780 |
| Total | | | | 14060304 | 2258845 | 100,000 | 100,000 | |

Detector A Channel 2 254nm

| Peak# | Ret. Time | Peak Start | Peak End | Area | Height | Area% | Height% | Resolution(USP) |
|---|---|---|---|---|---|---|---|---|
| 1 | 14,455 | 14,308 | 14,750 | 31427 | 5130 | 0,738 | 0,591 | -- |
| 2 | 15,148 | 15,000 | 15,250 | 31890 | 6528 | 0,749 | 0,752 | 4,337 |
| 3 | 15,419 | 15,250 | 15,667 | 4193089 | 856359 | 98,512 | 98,657 | 1,895 |
| Total | | | | 4256406 | 868017 | 100,000 | 100,000 | |

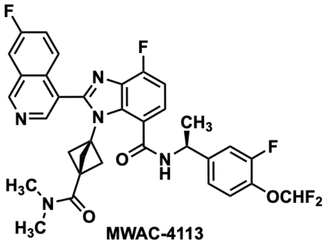


**MWAC-4113**

### Chromatogram

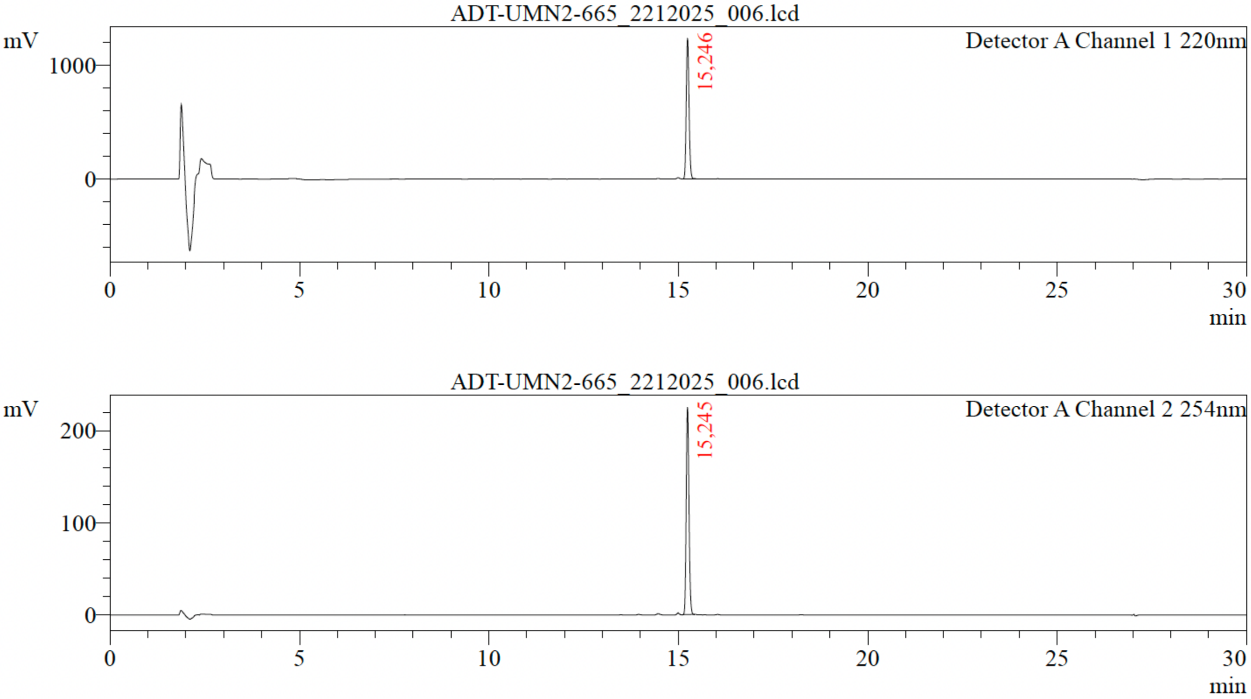


Detector A Channel 1 220nm

| Peak# | Ret. Time | Peak Start | Peak End | Area | Height | Area% | Height% | Resolution(USP) |
|---|---|---|---|---|---|---|---|---|
| 1 | 15,246 | 15,108 | 15,658 | 6167702 | 1231668 | 100,000 | 100,000 | -- |
| Total | | | | 6167702 | 1231668 | 100,000 | 100,000 | |

Detector A Channel 2 254nm

| Peak# | Ret. Time | Peak Start | Peak End | Area | Height | Area% | Height% | Resolution(USP) |
|---|---|---|---|---|---|---|---|---|
| 1 | 15,245 | 15,117 | 15,425 | 1105353 | 225150 | 100,000 | 100,000 | -- |
| Total | | | | 1105353 | 225150 | 100,000 | 100,000 | |

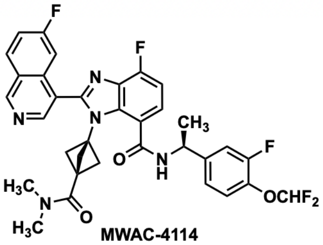


**MWAC-4114**

### Chromatogram

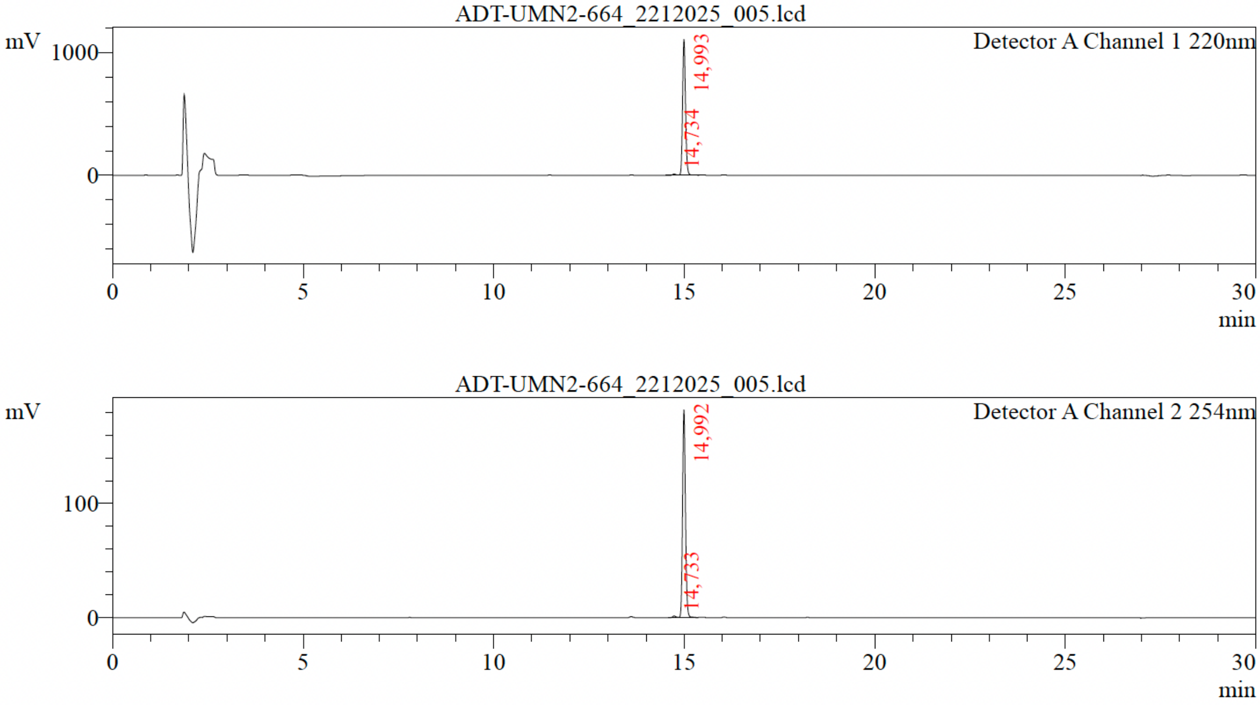


Detector A Channel 1 220nm

| Peak# | Ret. Time | Peak Start | Peak End | Area | Height | Area% | Height% | Resolution(USP) |
|---|---|---|---|---|---|---|---|---|
| 1 | 14,734 | 14,517 | 14,867 | 60419 | 9417 | 1,035 | 0,844 | -- |
| 2 | 14,993 | 14,867 | 15,375 | 5777945 | 1107014 | 98,965 | 99,156 | 1,576 |
| Total | | | | 5838364 | 1116431 | 100,000 | 100,000 | |

Detector A Channel 2 254nm

| Peak# | Ret. Time | Peak Start | Peak End | Area | Height | Area% | Height% | Resolution(USP) |
|---|---|---|---|---|---|---|---|---|
| 1 | 14,733 | 14,583 | 14,850 | 9266 | 1506 | 0,975 | 0,820 | -- |
| 2 | 14,992 | 14,850 | 15,358 | 941368 | 182181 | 99,025 | 99,180 | 1,590 |
| Total | | | | 950634 | 183687 | 100,000 | 100,000 | |

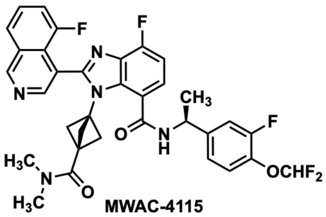


**MWAC-4115**

### Chromatogram

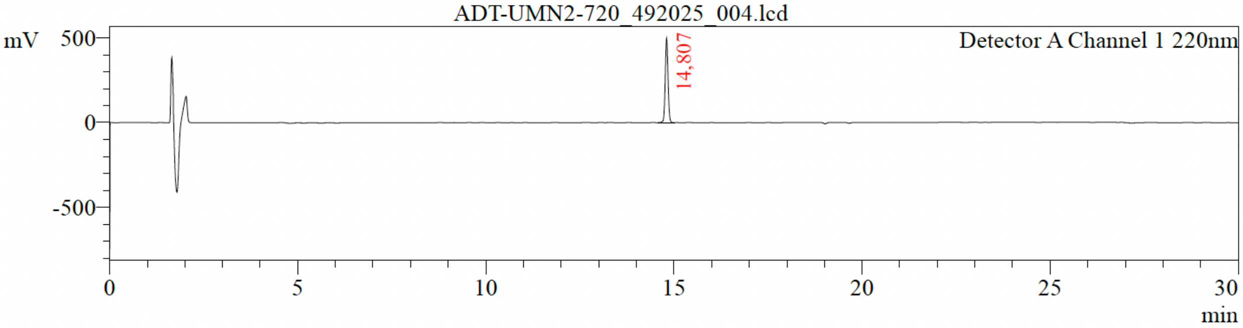


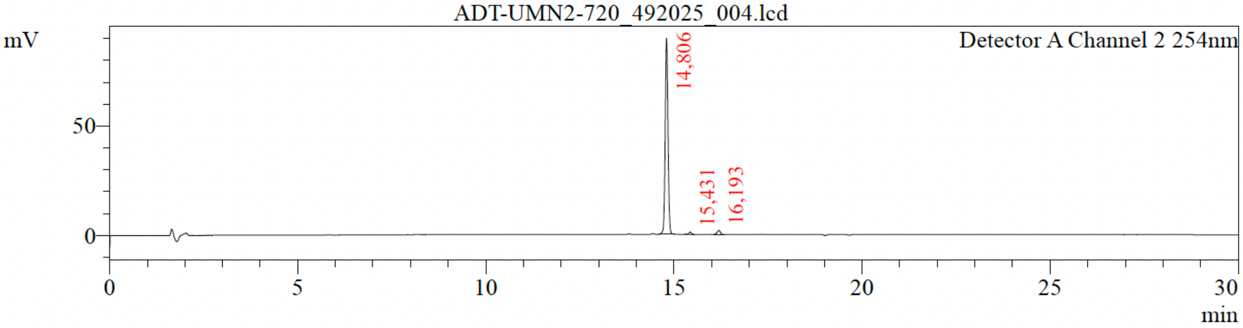


Detector A Channel 1 220nm

| Peak# | Ret. Time | Peak Start | Peak End | Area | Height | Area% | Height% | Resolution(USP) |
|---|---|---|---|---|---|---|---|---|
| 1 | 14,807 | 14,575 | 15,017 | 2536018 | 496948 | 100,000 | 100,000 | -- |
| Total | | | | 2536018 | 496948 | 100,000 | 100,000 | |

Detector A Channel 2 254nm

| Peak# | Ret. Time | Peak Start | Peak End | Area | Height | Area% | Height% | Resolution(USP) |
|---|---|---|---|---|---|---|---|---|
| 1 | 14,806 | 14,608 | 15,008 | 457865 | 89624 | 96,605 | 96,846 | -- |
| 2 | 15,431 | 15,300 | 15,550 | 5380 | 1056 | 1,135 | 1,141 | 4,220 |
| 3 | 16,193 | 16,050 | 16,358 | 10709 | 1863 | 2,260 | 2,013 | 4,836 |
| Total | | | | 473954 | 92542 | 100,000 | 100,000 | |

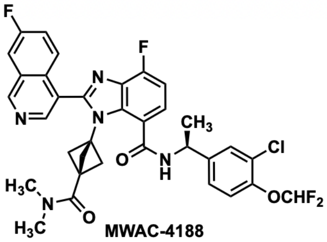


**MWAC-4188**

### Chromatogram

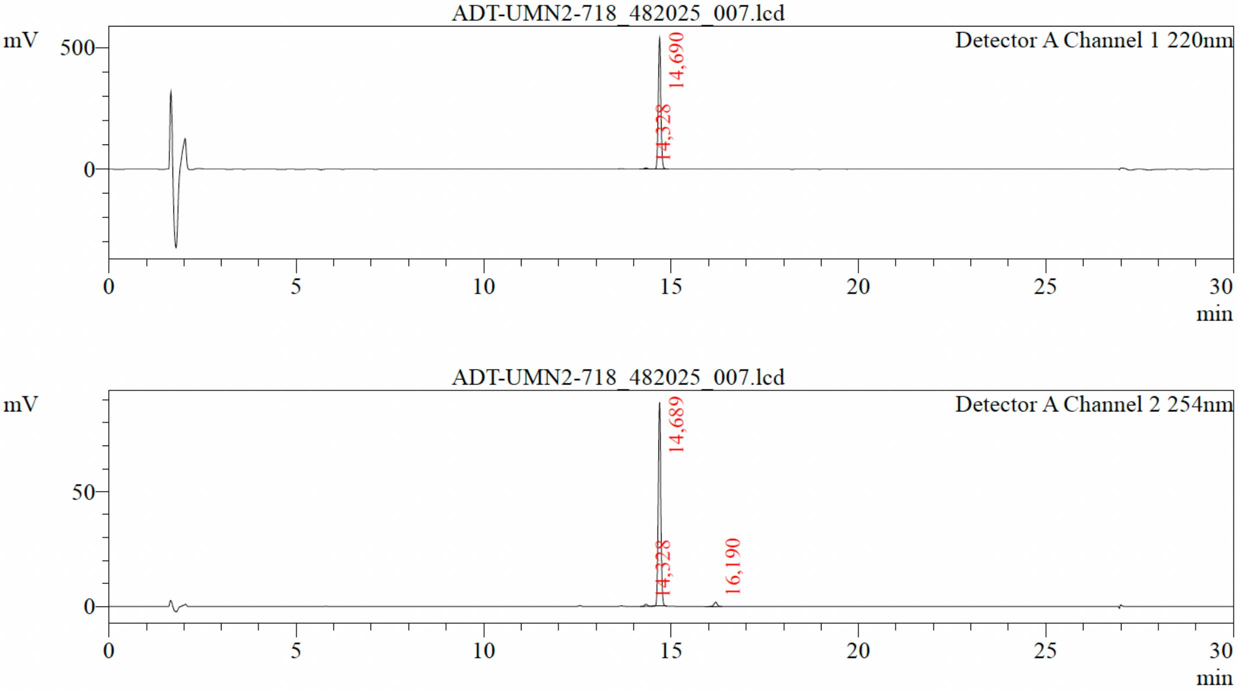


Detector A Channel 1 220nm

| Peak# | Ret. Time | Peak Start | Peak End | Area | Height | Area% | Height% | Resolution(USP) |
| --- | --- | --- | --- | --- | --- | --- | --- | --- |
| 1 | 14,328 | 14,167 | 14,500 | 28998 | 5282 | 1,053 | 0,971 | -- |
| 2 | 14,690 | 14,500 | 14,917 | 2724236 | 538818 | 98,947 | 99,029 | 2,396 |
| Total | | | | 2753234 | 544100 | 100,000 | 100,000 | |

Detector A Channel 2 254nm

| Peak# | Ret. Time | Peak Start | Peak End | Area | Height | Area% | Height% | Resolution(USP) |
| --- | --- | --- | --- | --- | --- | --- | --- | --- |
| 1 | 14,328 | 14,192 | 14,508 | 5215 | 951 | 1,119 | 1,037 | -- |
| 2 | 14,689 | 14,508 | 14,883 | 448661 | 88795 | 96,280 | 96,886 | 2,376 |
| 3 | 16,190 | 15,958 | 16,350 | 12122 | 1903 | 2,601 | 2,077 | 9,403 |
| Total | | | | 465997 | 91649 | 100,000 | 100,000 | |

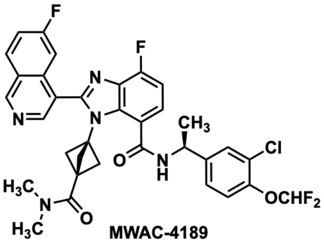


**MWAC-4189**

### Chromatogram

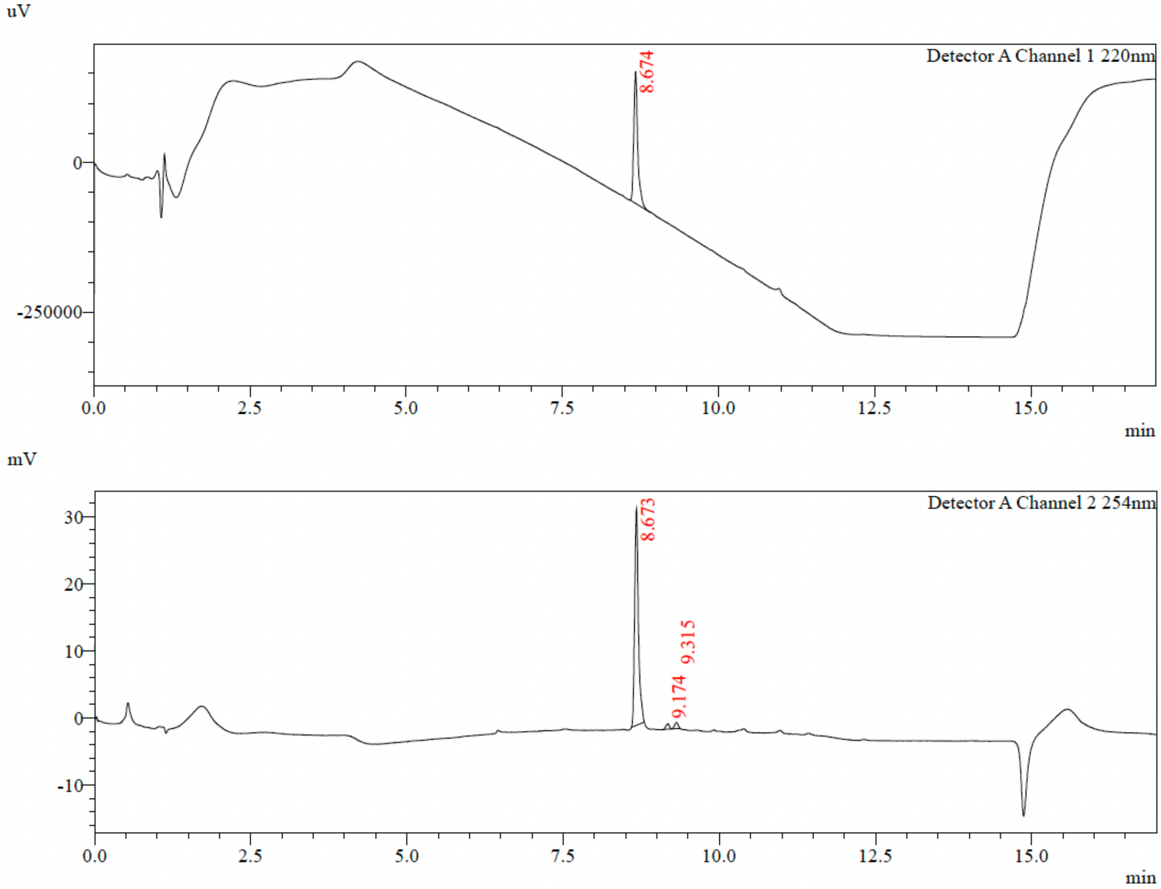


Detector A Channel 1 220nm

| Peak# | Ret. Time | Peak Start | Peak End | Area | Height | Area% | Height% | Resolution(USP) |
|---|---|---|---|---|---|---|---|---|
| 1 | 8.674 | 8.580 | 8.913 | 956949 | 220272 | 100.000 | 100.000 | -- |
| Total | | | | 956949 | 220272 | 100.000 | 100.000 | |

Detector A Channel 2 254nm

| Peak# | Ret. Time | Peak Start | Peak End | Area | Height | Area% | Height% | Resolution(USP) |
|---|---|---|---|---|---|---|---|---|
| 1 | 8.673 | 8.593 | 8.800 | 133590 | 32075 | 95.152 | 94.957 | -- |
| 2 | 9.174 | 9.080 | 9.247 | 3098 | 788 | 2.207 | 2.333 | 4.599 |
| 3 | 9.315 | 9.247 | 9.380 | 3708 | 915 | 2.641 | 2.710 | 1.272 |
| Total | | | | 140396 | 33778 | 100.000 | 100.000 | |

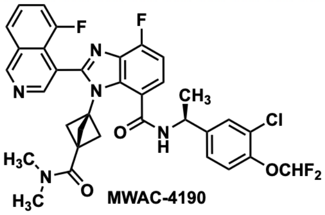


**MWAC-4190**

### 15. Characterization Spectra:

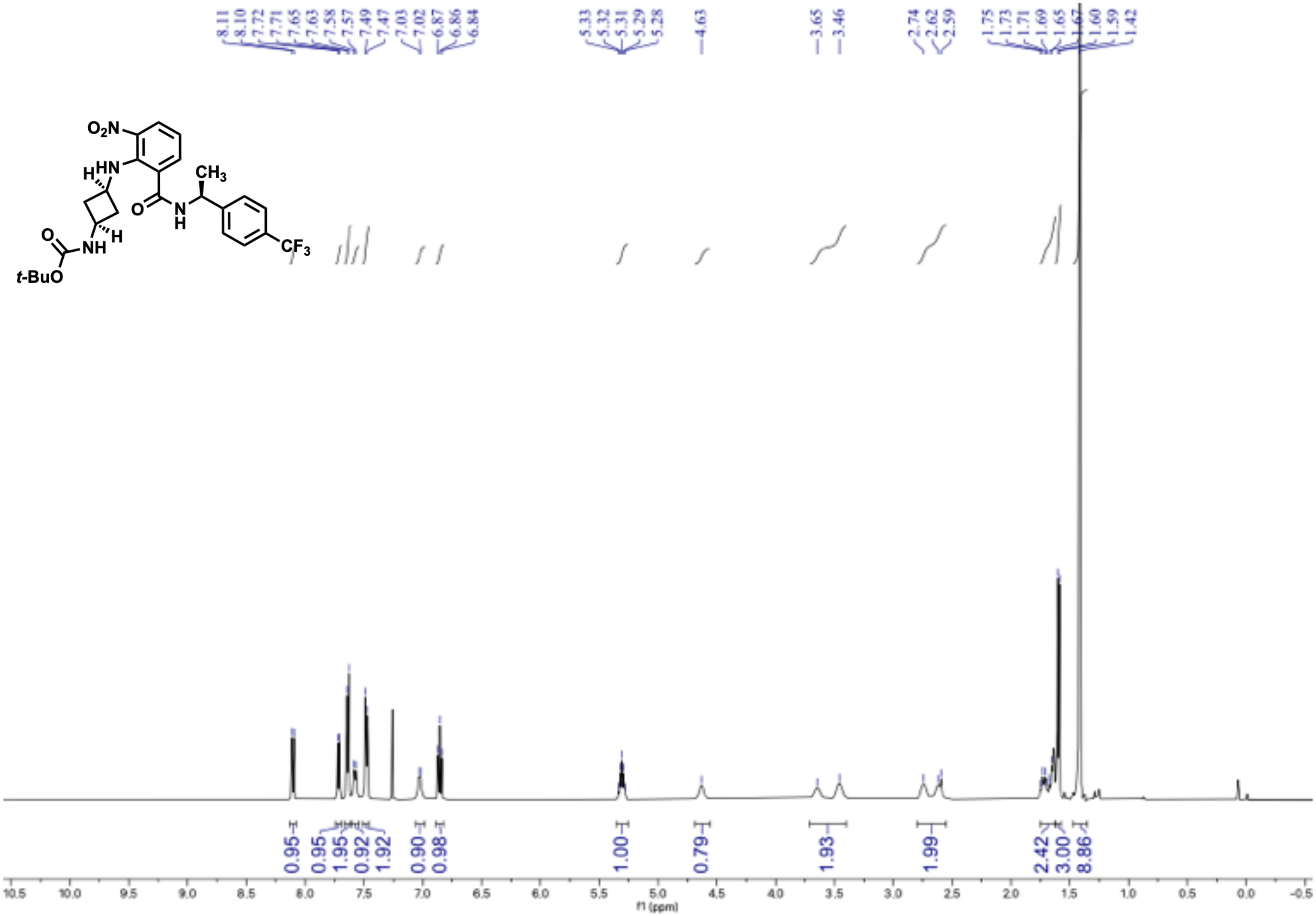

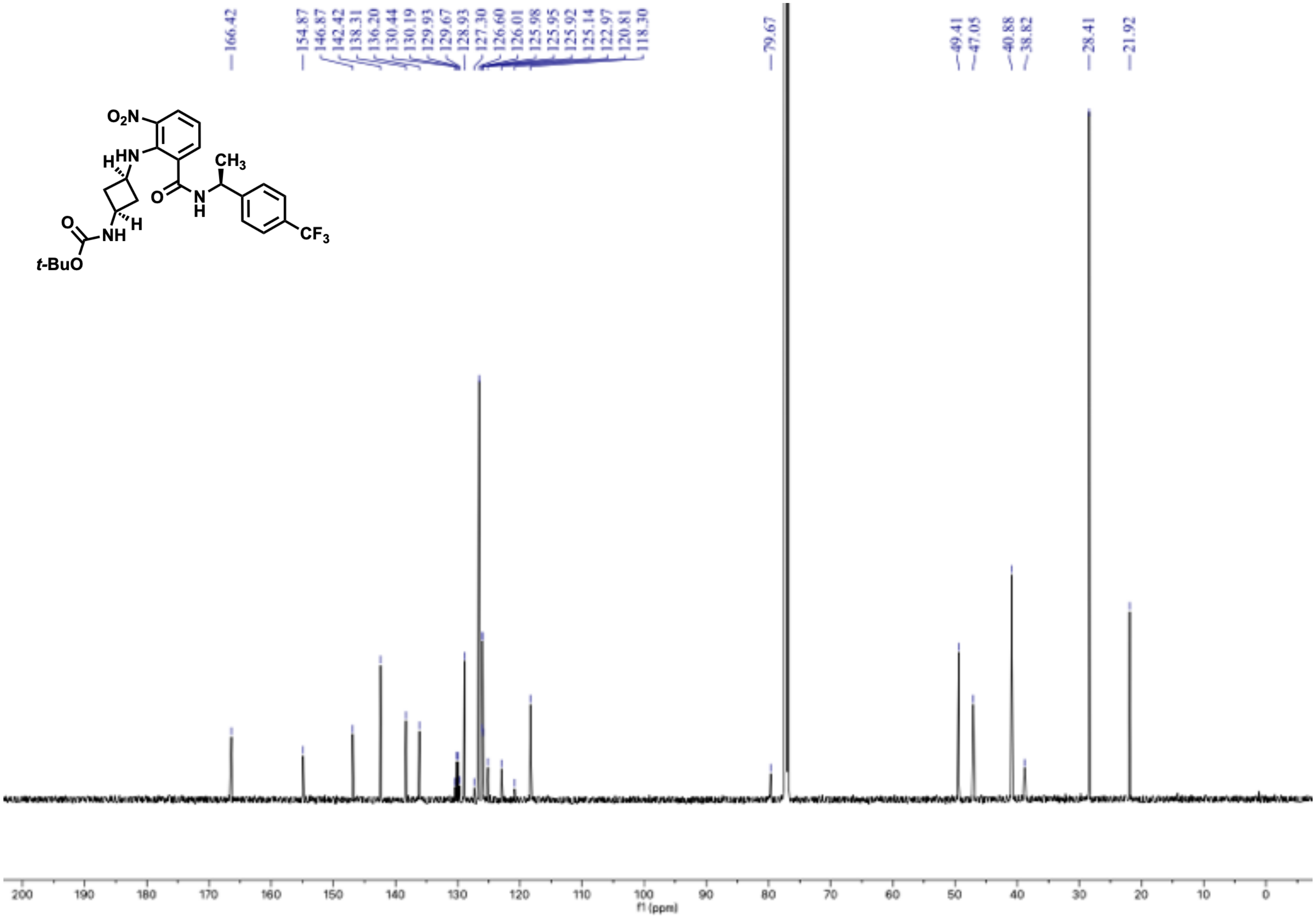

166.42
154.87
146.87
142.42
138.31
136.20
130.44
130.19
129.93
129.67
128.93
127.30
126.60
126.01
125.98
125.95
125.92
125.14
122.97
120.81
118.30
79.67
49.41
47.05
40.88
38.82
28.41
21.92
$O_2N$
HN
H
$CH_3$
O
N
H
H
O
NH
$CF_3$
*t*-BuO
200 190 180 170 160 150 140 130 120 110 100 90 80 70 60 50 40 30 20 10 0
f1 (ppm)

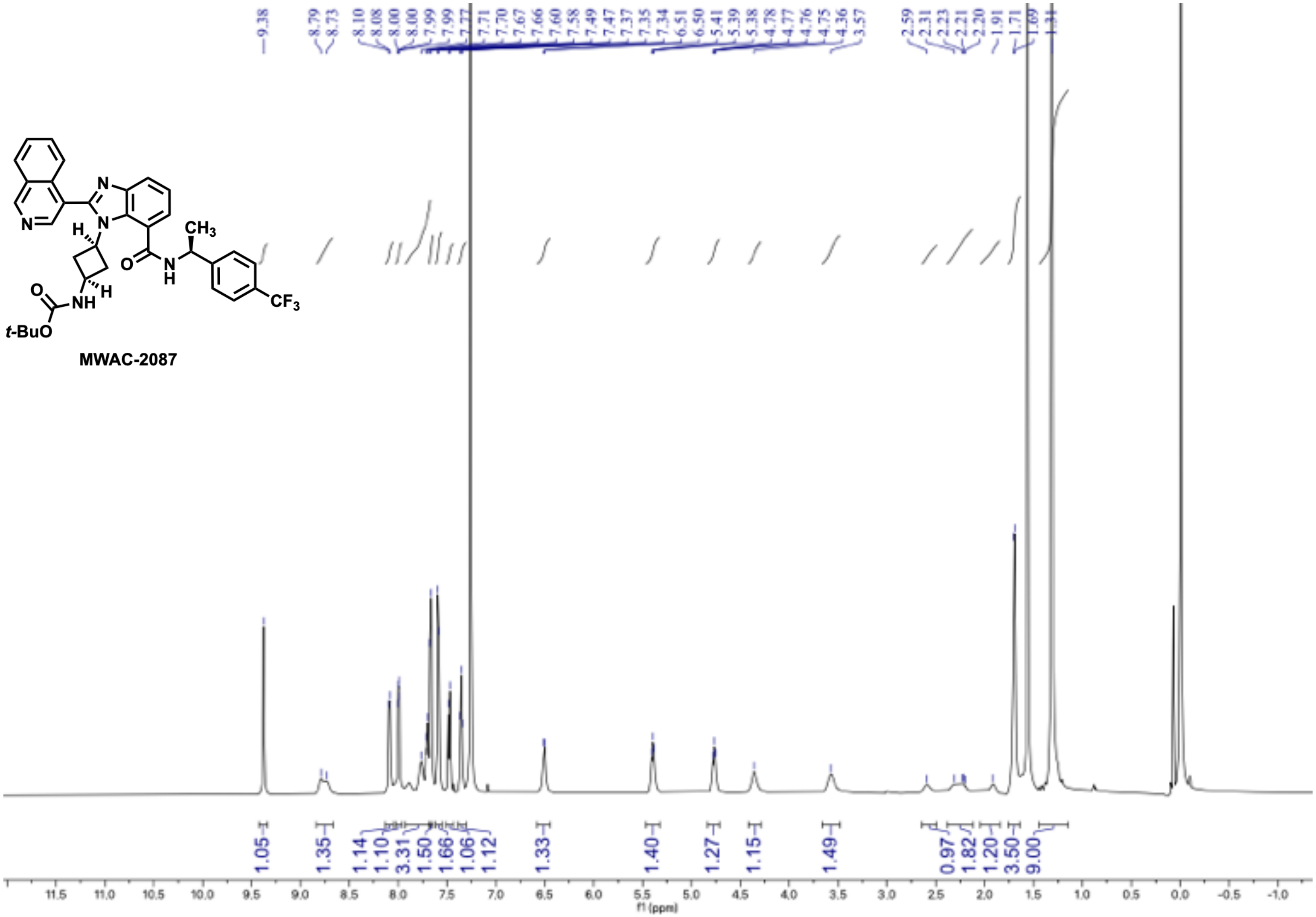

9.38 8.79 8.73 8.10 8.08 8.00 8.00 7.99 7.99 7.77 7.71 7.70 7.67 7.66 7.60 7.58 7.49 7.47 7.37 7.35 7.34 6.51 6.50 5.41 5.39 5.38 4.78 4.77 4.76 4.75 4.36 3.57 2.59 2.31 2.23 2.21 2.20 1.91 1.71 1.69 1.31
N
N
N
H
$CH_3$
O
N
H
H
O
NH
$CF_3$
*t*-BuO
1.05 1.35 1.14 1.10 3.31 1.50 1.66 1.06 1.12 1.33 1.40 1.27 1.15 1.49 0.97 1.82 1.20 3.50 9.00
11.5 11.0 10.5 10.0 9.5 9.0 8.5 8.0 7.5 7.0 6.5 6.0 5.5 5.0 4.5 4.0 3.5 3.0 2.5 2.0 1.5 1.0 0.5 0.0 -0.5 -1.0
f1 (ppm)


**MWAC-2087**

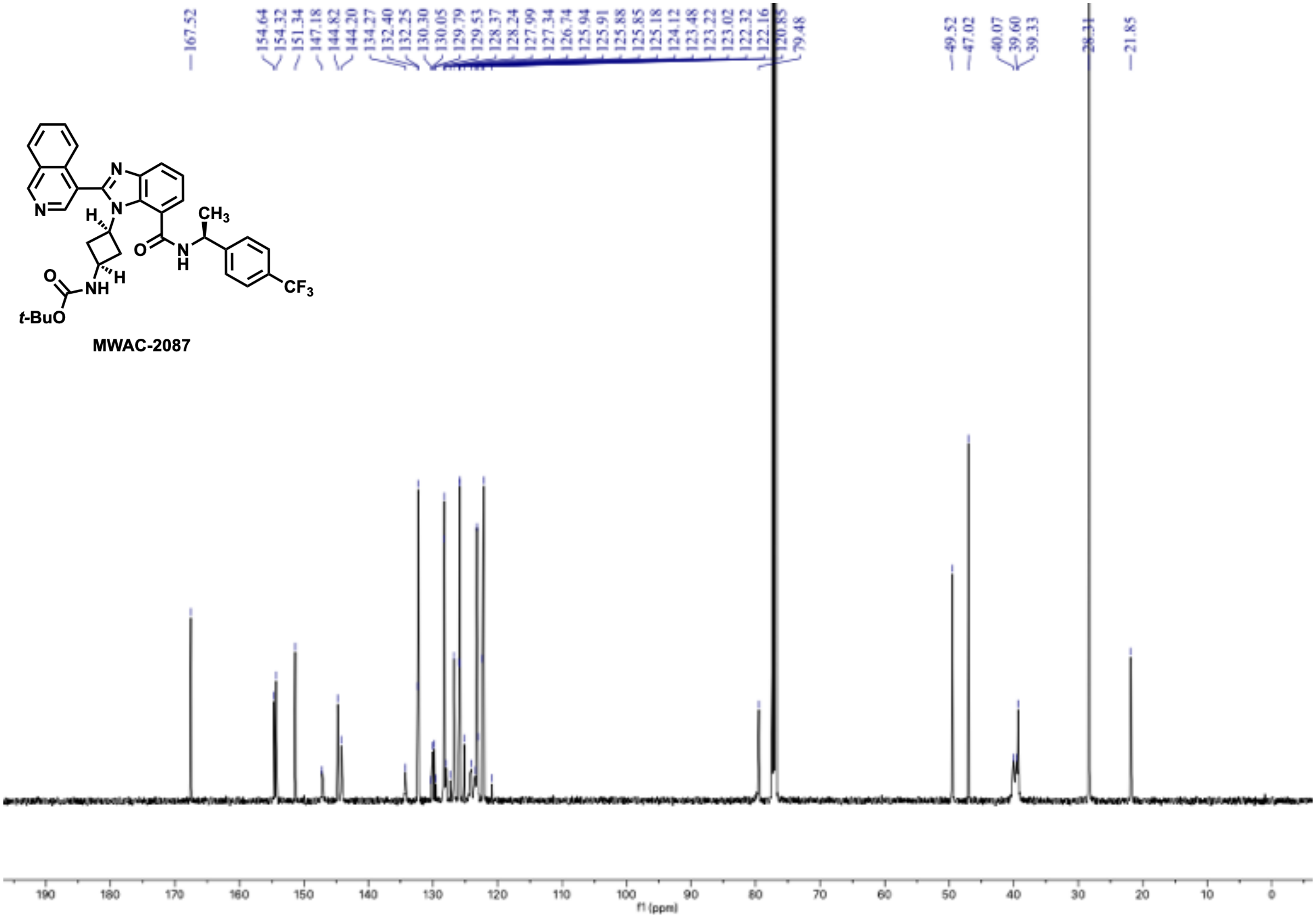

167.52
154.64
154.32
151.34
147.18
144.82
144.20
134.27
132.40
132.25
130.30
130.05
129.79
129.53
128.37
128.24
127.99
127.34
126.74
125.94
125.91
125.88
125.85
125.18
124.12
123.48
123.22
123.02
122.32
122.16
120.85
79.48
49.52
47.02
40.07
39.60
39.33
28.31
21.85
N
N
N
H
$CH_3$
O
N
H
$CF_3$
H
NH
O
*t*-BuO
190 180 170 160 150 140 130 120 110 100 90 80 70 60 50 40 30 20 10 0
f1 (ppm)


**MWAC-2087**

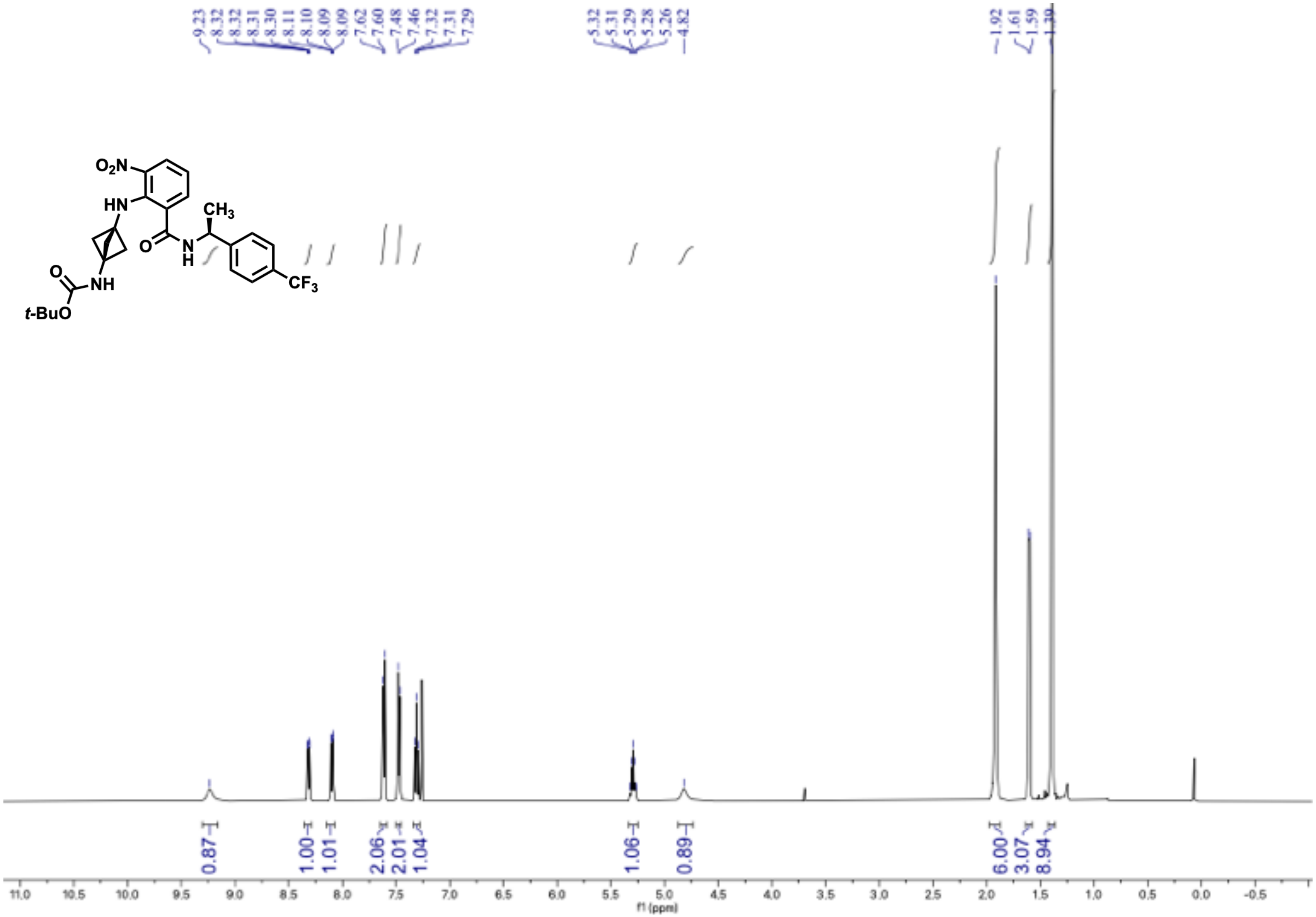


9.23
8.32
8.32
8.31
8.30
8.11
8.10
8.09
8.09
7.62
7.60
7.48
7.46
7.32
7.31
7.29
5.32
5.31
5.29
5.28
5.26
4.82
1.92
1.61
1.59
1.39
$O_2N$
HN
$CH_3$
O
N
H
$CF_3$
O
NH
*t*-BuO
0.87
1.00
1.01
2.06
2.01
1.04
1.06
0.89
6.00
3.07
8.94
11.0 10.5 10.0 9.5 9.0 8.5 8.0 7.5 7.0 6.5 6.0 5.5 5.0 4.5 4.0 3.5 3.0 2.5 2.0 1.5 1.0 0.5 0.0 -0.5
f1 (ppm)

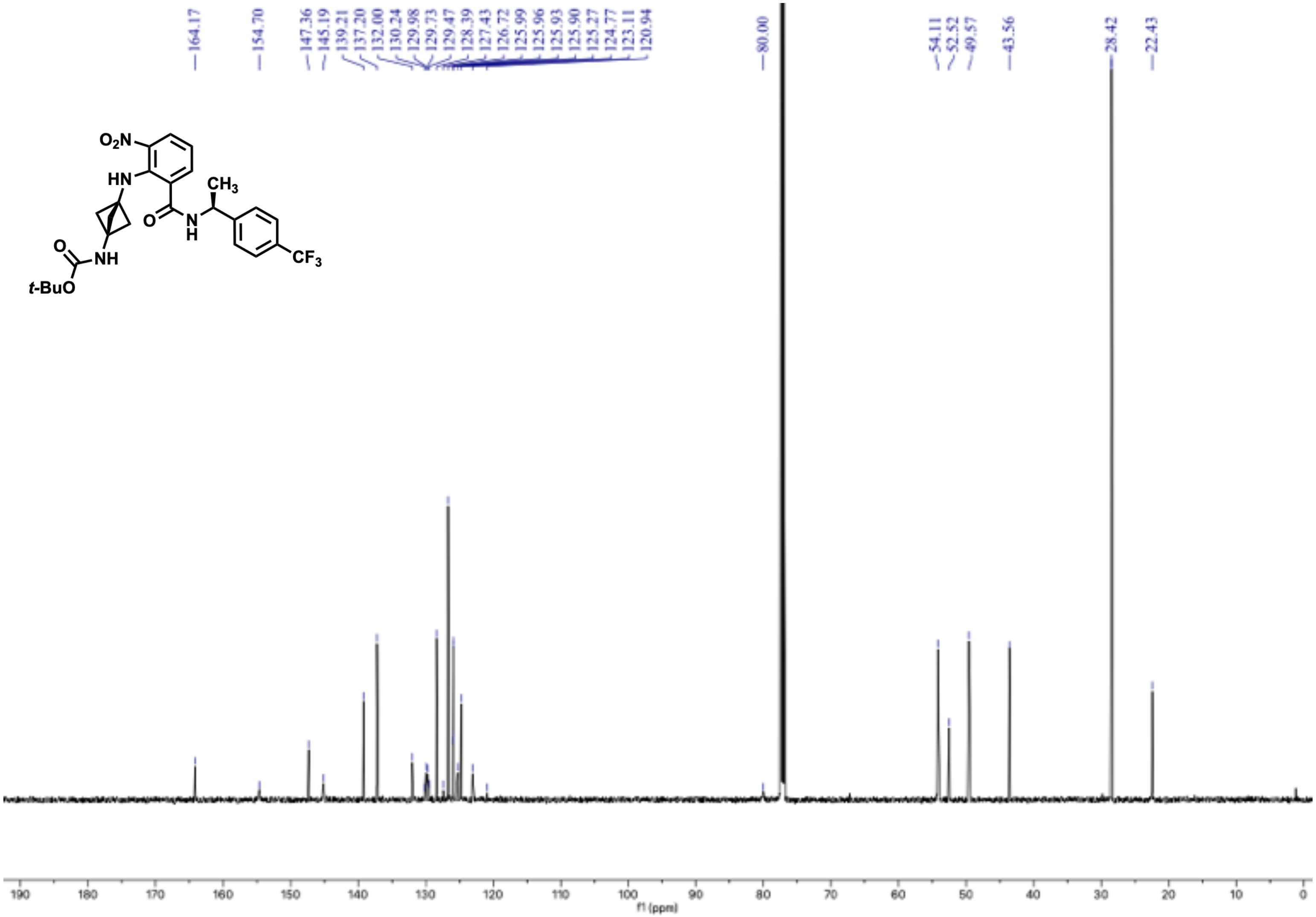

164.17
154.70
147.36
145.19
139.21
137.20
132.00
130.24
129.98
129.73
129.47
128.39
127.43
126.72
125.99
125.96
125.93
125.90
125.27
124.77
123.11
120.94
80.00
54.11
52.52
49.57
43.56
28.42
22.43
$O_2N$
HN
$CH_3$
O
N
H
$CF_3$
O
NH
*t*-BuO
190 180 170 160 150 140 130 120 110 100 90 80 70 60 50 40 30 20 10 0
f1 (ppm)

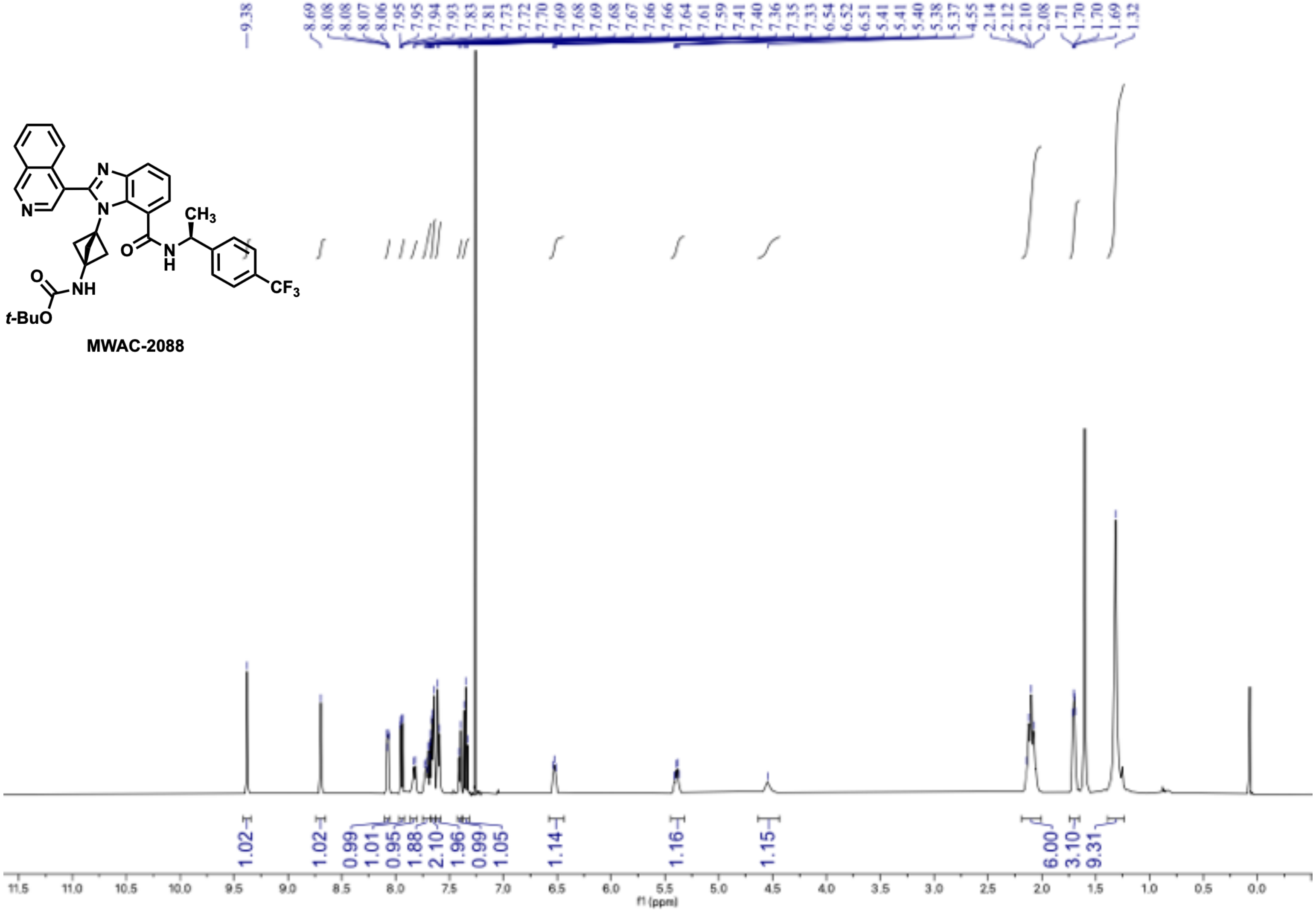

9.38
8.69
8.08
8.08
8.07
8.06
7.95
7.95
7.94
7.93
7.83
7.81
7.73
7.72
7.70
7.69
7.68
7.69
7.68
7.67
7.66
7.66
7.64
7.61
7.59
7.41
7.40
7.36
7.35
7.33
6.54
6.52
6.51
5.41
5.41
5.40
5.38
5.37
4.55
2.14
2.12
2.10
2.08
1.71
1.70
1.70
1.69
1.32
N
N
N
$CH_3$
O
N
H
$CF_3$
O
NH
*t*-BuO
**MWAC-2088**
1.02
1.02
0.99
1.01
0.95
1.88
2.10
1.96
0.99
1.05
1.14
1.16
1.15
6.00
3.10
9.31
11.5 11.0 10.5 10.0 9.5 9.0 8.5 8.0 7.5 7.0 6.5 6.0 5.5 5.0 4.5 4.0 3.5 3.0 2.5 2.0 1.5 1.0 0.5 0.0
f1 (ppm)

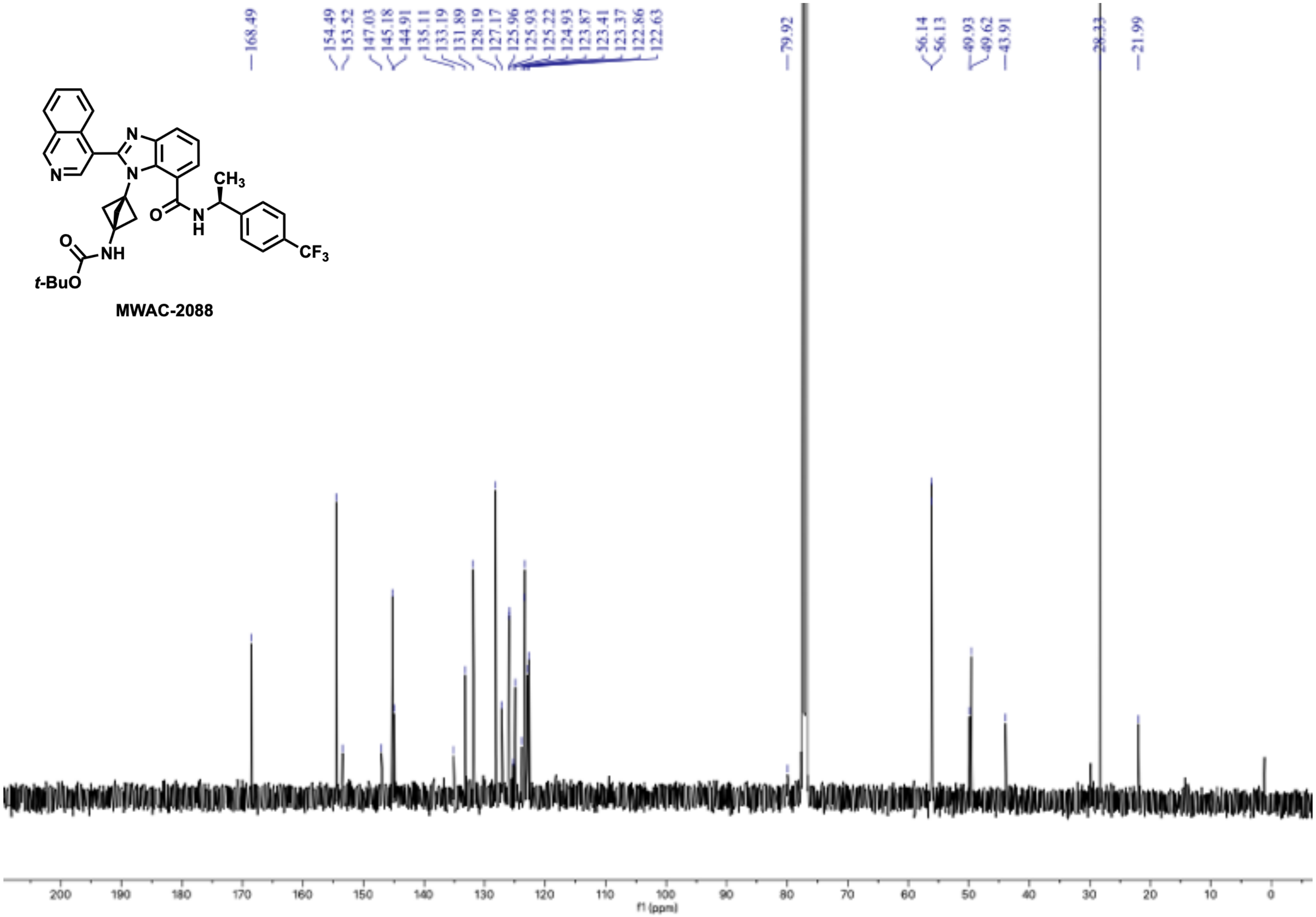

168.49
154.49
153.52
147.03
145.18
144.91
135.11
133.19
131.89
128.19
127.17
125.96
125.93
125.22
124.93
123.87
123.41
123.37
122.86
122.63
79.92
56.14
56.13
49.93
49.62
43.91
28.33
21.99
N
N
N
$CH_3$
O
N
H
$CF_3$
O
NH
*t*-BuO
200 190 180 170 160 150 140 130 120 110 100 90 80 70 60 50 40 30 20 10 0
f1 (ppm)


**MWAC-2088**

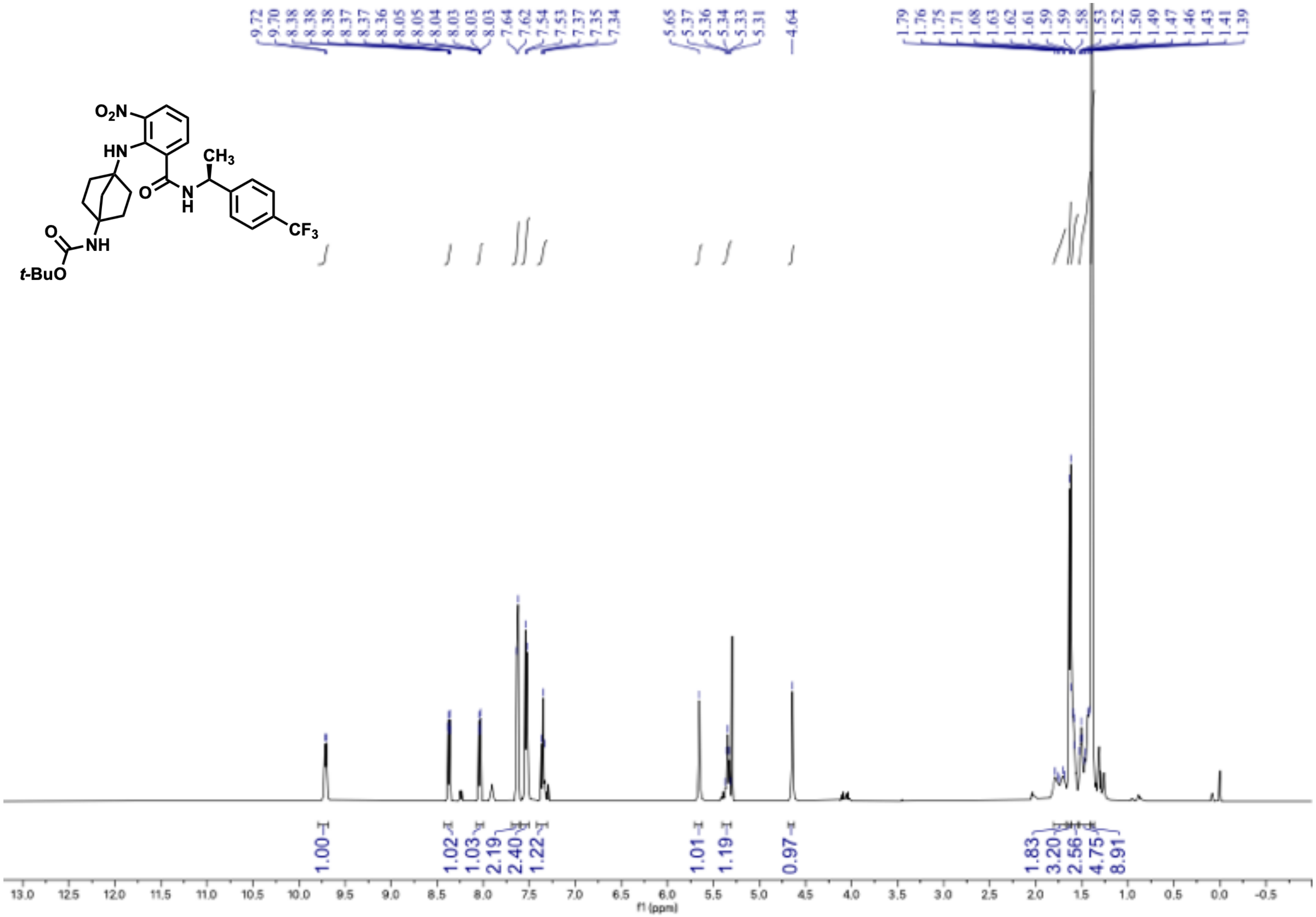

9.72 9.70 8.38 8.38 8.38 8.37 8.37 8.36 8.05 8.05 8.04 8.03 8.03 8.03 7.64 7.62 7.54 7.53 7.37 7.35 7.34
5.65 5.37 5.36 5.34 5.33 5.31
4.64
1.79 1.76 1.75 1.71 1.68 1.63 1.62 1.61 1.59 1.59 1.58 1.53 1.52 1.50 1.49 1.47 1.46 1.43 1.41 1.39
$O_2N$
HN
$CH_3$
O
N
H
$CF_3$
O
NH
*t*-BuO
1.00 1.02 1.03 2.19 2.40 1.22 1.01 1.19 0.97 1.83 3.20 2.56 4.75 8.91
13.0 12.5 12.0 11.5 11.0 10.5 10.0 9.5 9.0 8.5 8.0 7.5 7.0 6.5 6.0 5.5 5.0 4.5 4.0 3.5 3.0 2.5 2.0 1.5 1.0 0.5 0.0 -0.5
f1 (ppm)

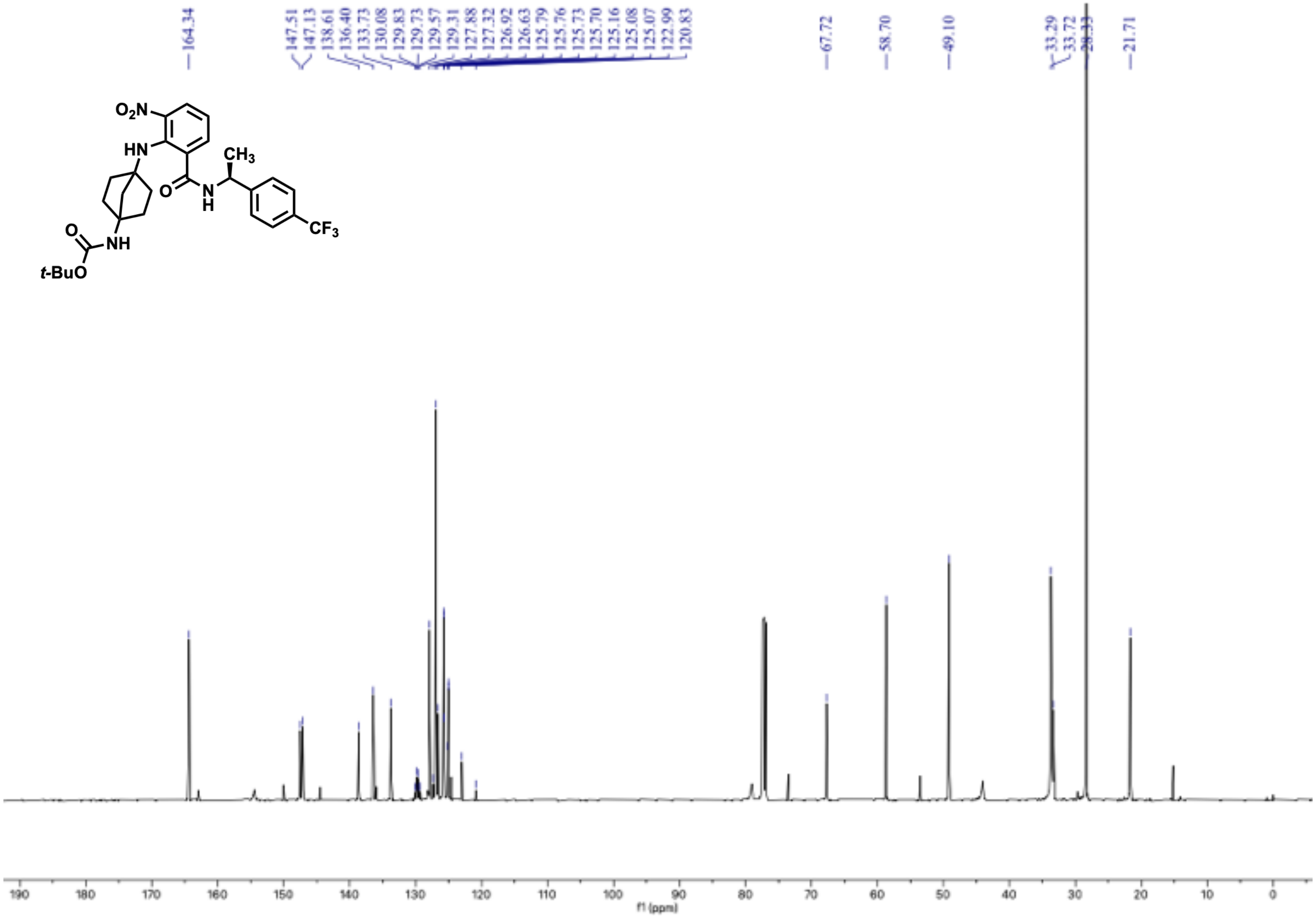

164.34
147.51
147.13
138.61
136.40
133.73
130.08
129.83
129.73
129.57
129.31
127.88
127.32
126.92
126.63
125.79
125.76
125.73
125.70
125.16
125.08
125.07
122.99
120.83
67.72
58.70
49.10
33.29
33.72
28.33
21.71
$O_2N$
HN
$CH_3$
O
N
H
$CF_3$
O
NH
*t*-BuO
190 180 170 160 150 140 130 120 110 100 90 80 70 60 50 40 30 20 10 0
f1 (ppm)

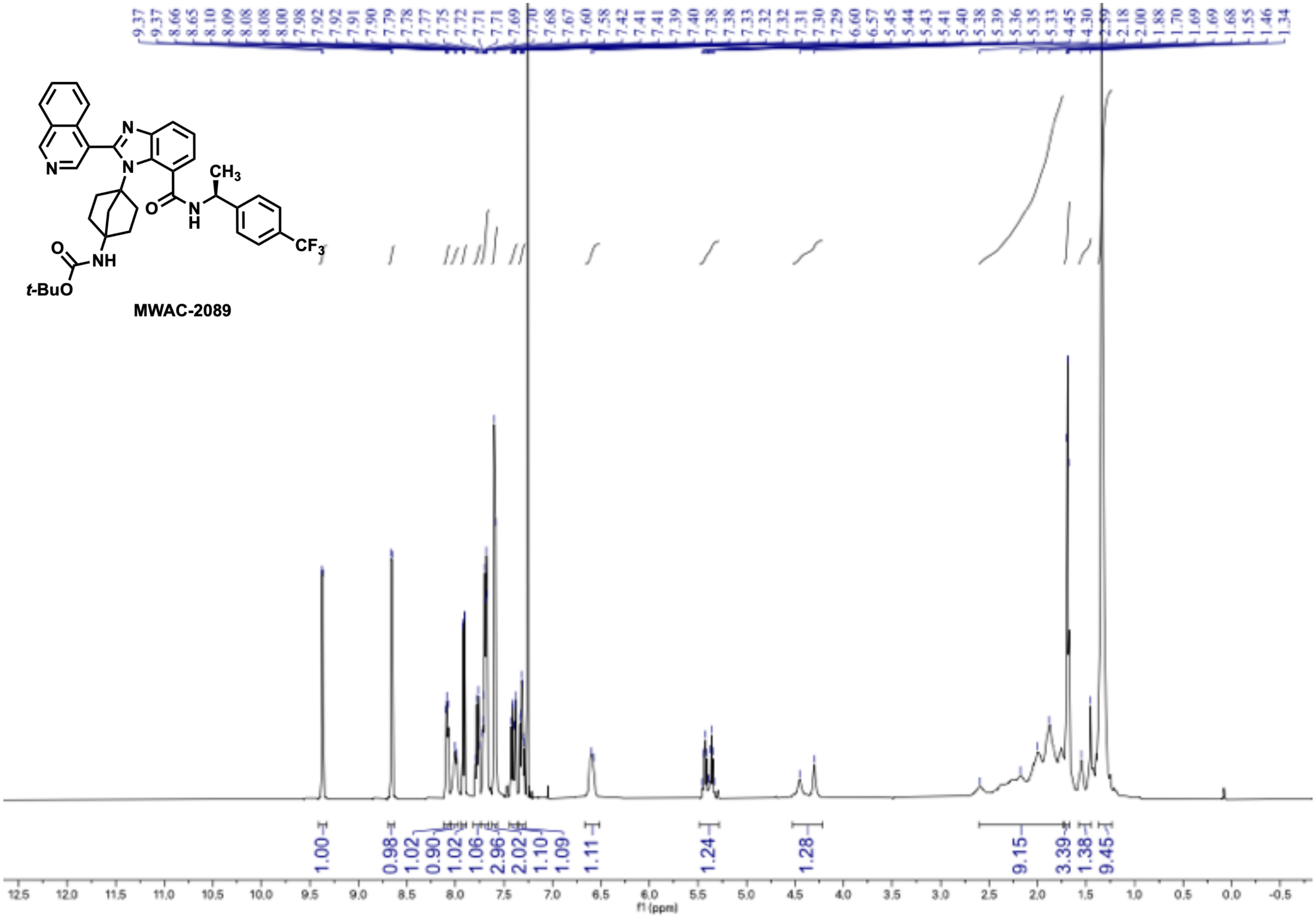

9.37 9.37 8.66 8.65 8.10 8.09 8.08 8.08 8.00 7.98 7.92 7.92 7.91 7.90 7.79 7.78 7.77 7.75 7.72 7.71 7.71 7.69 7.70 7.68 7.67 7.60 7.58 7.42 7.41 7.41 7.39 7.40 7.38 7.38 7.33 7.32 7.32 7.31 7.30 7.29 6.60 6.57 5.45 5.44 5.43 5.41 5.40 5.38 5.39 5.36 5.35 5.33 4.45 4.30 2.59 2.18 2.00 1.88 1.70 1.69 1.69 1.68 1.55 1.46 1.34
N
N
N
$CH_3$
O
N
H
$CF_3$
O
NH
*t*-BuO
1.00 0.98 1.02 0.90 1.02 1.06 2.96 2.02 1.10 1.09 1.11 1.24 1.28 9.15 3.39 1.38 9.45
12.5 12.0 11.5 11.0 10.5 10.0 9.5 9.0 8.5 8.0 7.5 7.0 6.5 6.0 5.5 5.0 4.5 4.0 3.5 3.0 2.5 2.0 1.5 1.0 0.5 0.0 -0.5
f1 (ppm)


**MWAC-2089**

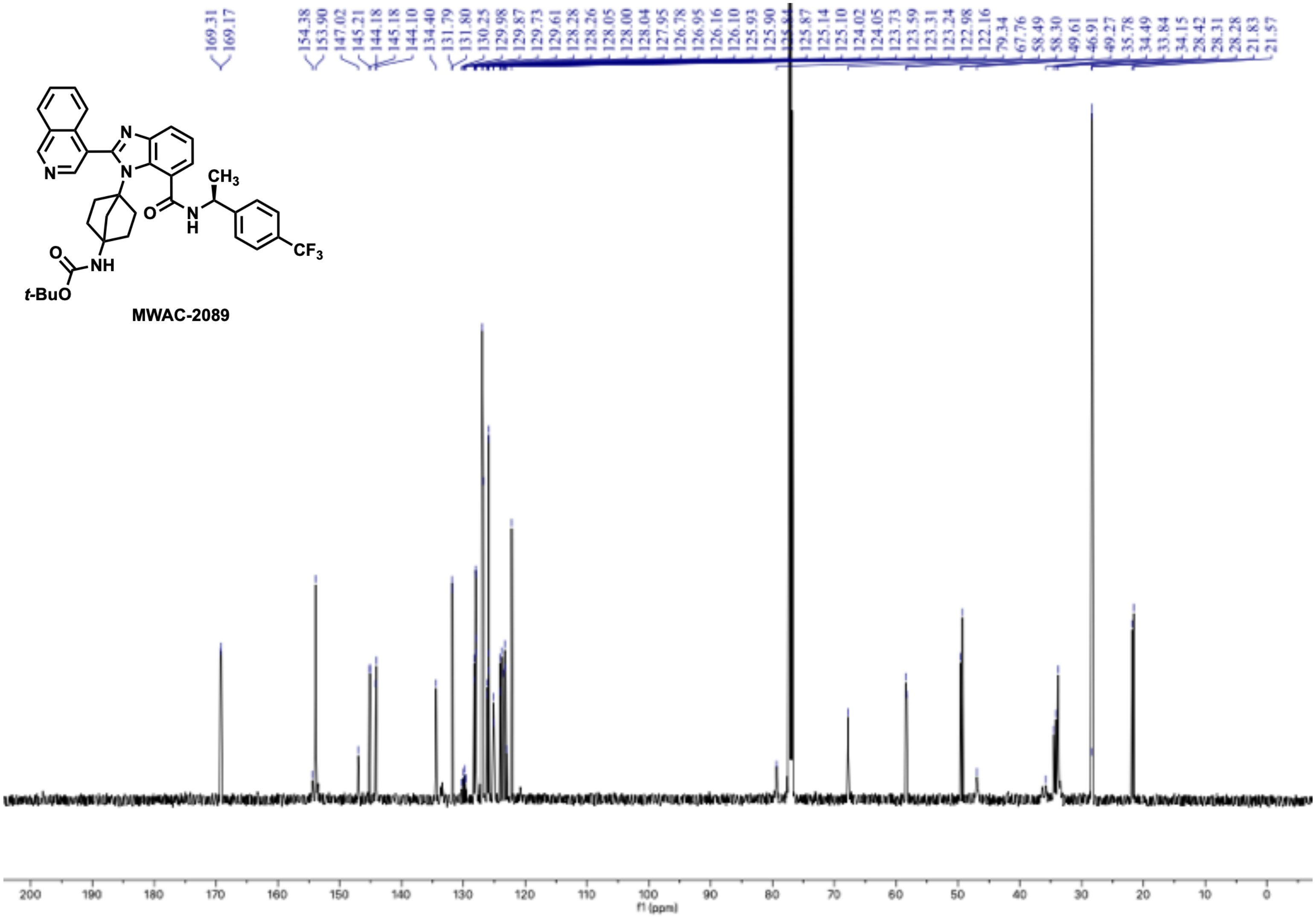

169.31
169.17
154.38
153.90
147.02
145.21
144.18
145.18
144.10
134.40
131.79
131.80
130.25
129.98
129.87
129.73
129.61
128.28
128.26
128.05
128.00
128.04
127.95
126.78
126.95
126.16
126.10
125.93
125.90
125.84
125.87
125.14
125.10
124.02
124.05
123.73
123.59
123.31
123.24
122.98
122.16
79.34
67.76
58.49
58.30
49.61
46.91
49.27
35.78
34.49
33.84
34.15
28.42
28.31
28.28
21.83
21.57
N
N
N
O
N
H
$CH_3$
$CF_3$
NH
O
*t*-BuO
200 190 180 170 160 150 140 130 120 110 100 90 80 70 60 50 40 30 20 10 0
f1 (ppm)


**MWAC-2089**

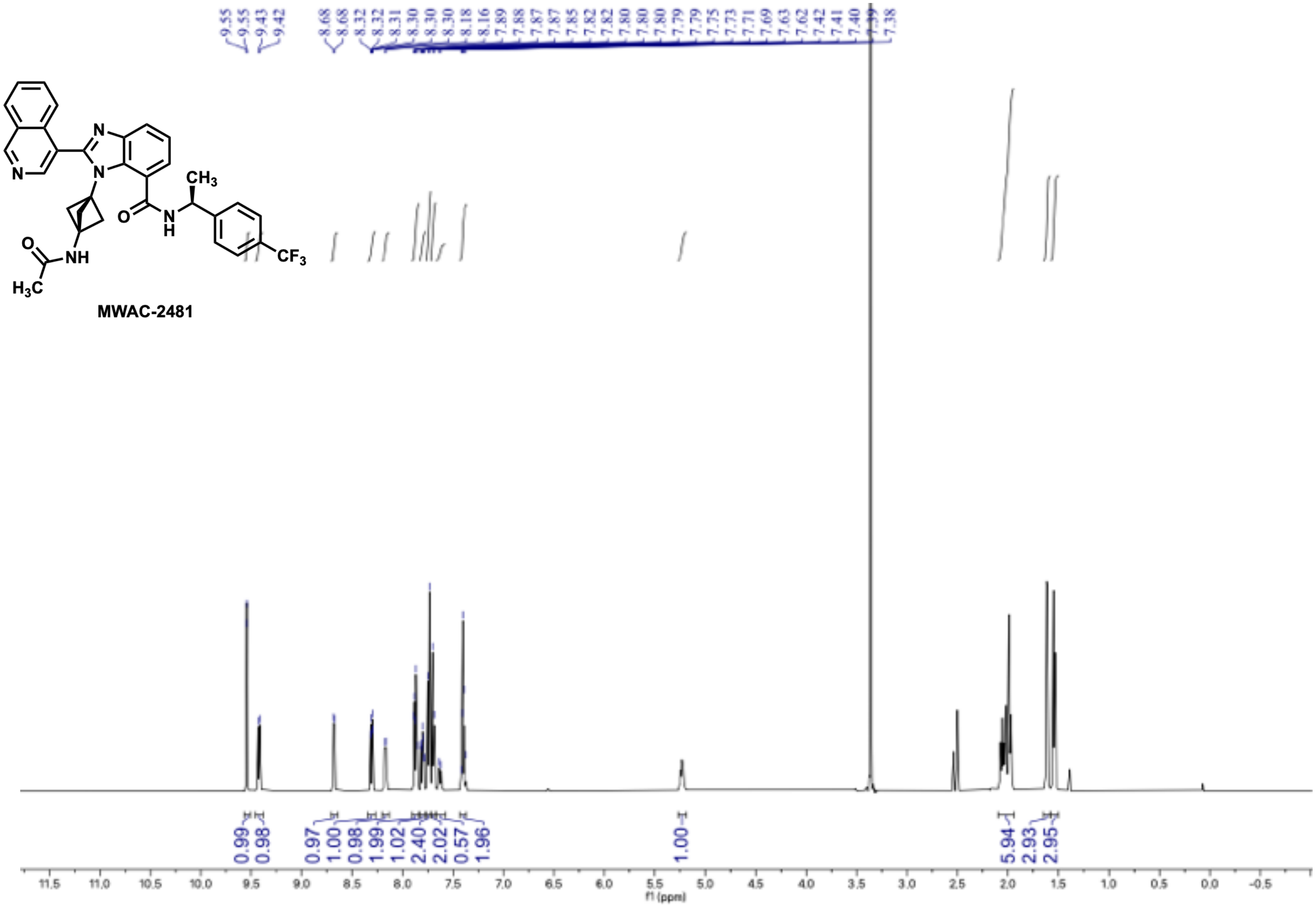

N
N
N
O
N
H
$CH_3$
$CF_3$
O
NH
$H_3C$
MWAC-2481
9.55
9.55
9.43
9.42
8.68
8.68
8.32
8.32
8.31
8.30
8.30
8.30
8.18
8.16
7.89
7.88
7.87
7.87
7.85
7.82
7.82
7.80
7.80
7.80
7.79
7.79
7.75
7.73
7.71
7.69
7.63
7.62
7.42
7.41
7.40
7.39
7.38
0.99
0.98
0.97
1.00
0.98
1.99
1.02
2.40
2.02
0.57
1.96
1.00
5.94
2.93
2.95
11.5
11.0
10.5
10.0
9.5
9.0
8.5
8.0
7.5
7.0
6.5
6.0
5.5
5.0
4.5
4.0
3.5
3.0
2.5
2.0
1.5
1.0
0.5
0.0
-0.5
f1 (ppm)

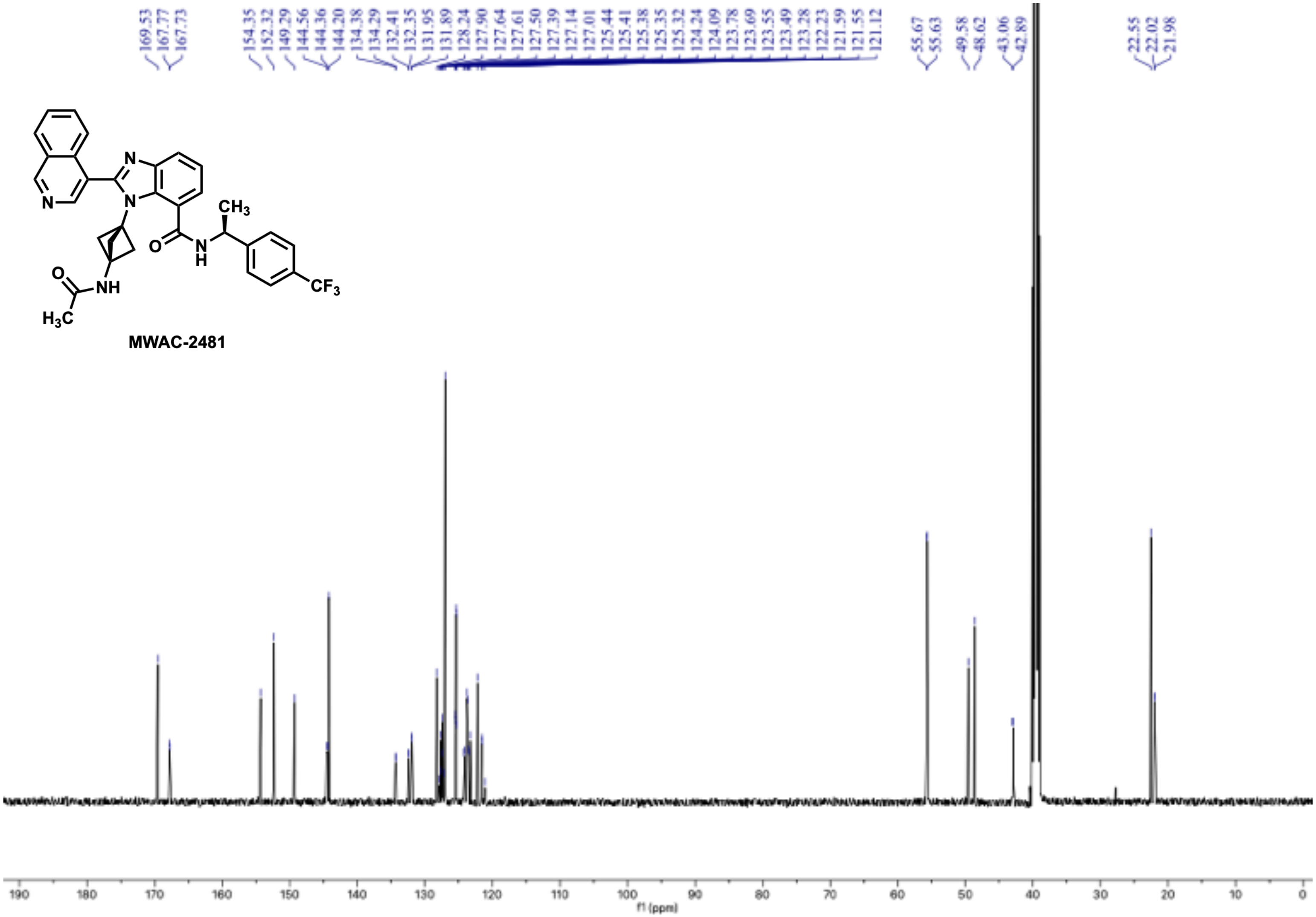

169.53
167.77
167.73
154.35
152.32
149.29
144.56
144.36
144.20
134.38
134.29
132.41
132.35
131.95
131.89
128.24
127.90
127.64
127.61
127.50
127.39
127.14
127.01
125.44
125.41
125.38
125.35
125.32
124.24
124.09
123.78
123.69
123.55
123.49
123.28
122.23
121.59
121.55
121.12
55.67
55.63
49.58
48.62
43.06
42.89
22.55
22.02
21.98
N
N
N
$CH_3$
O
N
H
$CF_3$
O
NH
$H_3C$
MWAC-2481
190 180 170 160 150 140 130 120 110 100 90 80 70 60 50 40 30 20 10 0
f1 (ppm)

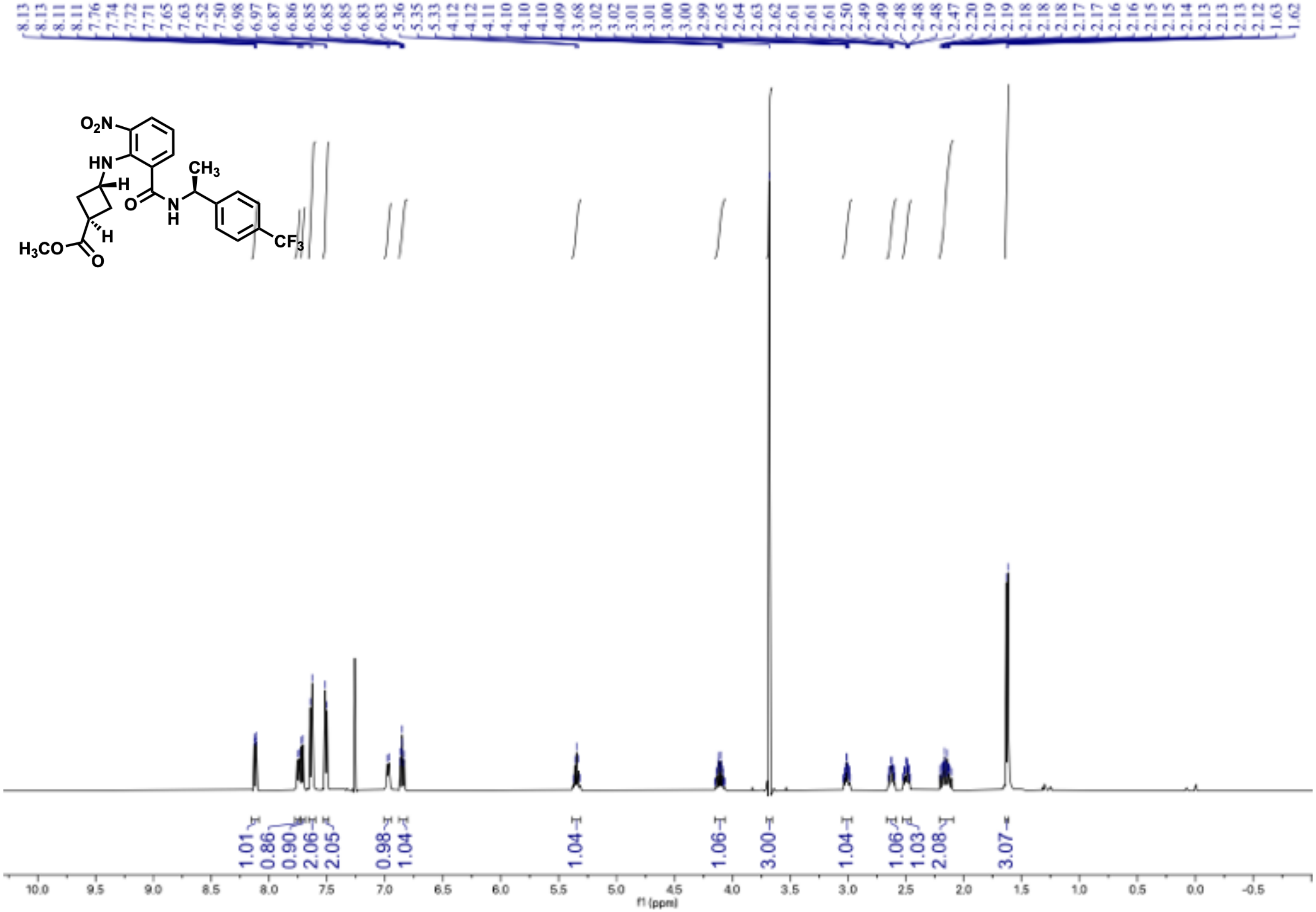

8.13 8.13 8.11 8.11 7.76 7.74 7.72 7.71 7.65 7.63 7.52 7.50 6.98 6.97 6.87 6.86 6.85 6.85 6.85 6.83 6.83 5.36 5.35 5.33 4.12 4.12 4.11 4.10 4.10 4.10 4.09 3.68 3.02 3.02 3.01 3.01 3.00 3.00 2.99 2.65 2.64 2.63 2.62 2.61 2.61 2.61 2.50 2.49 2.49 2.48 2.48 2.48 2.47 2.20 2.19 2.19 2.18 2.18 2.18 2.17 2.17 2.16 2.16 2.15 2.15 2.14 2.13 2.13 2.13 2.12 1.63 1.62
$O_2N$
HN
H
$CH_3$
O
N
H
H
$H_3CO$
O
$CF_3$
1.01 0.86 0.90 2.06 2.05 0.98 1.04 1.04 1.06 3.00 1.04 1.06 1.03 2.08 3.07
10.0 9.5 9.0 8.5 8.0 7.5 7.0 6.5 6.0 5.5 5.0 4.5 4.0 3.5 3.0 2.5 2.0 1.5 1.0 0.5 0.0 -0.5
f1 (ppm)

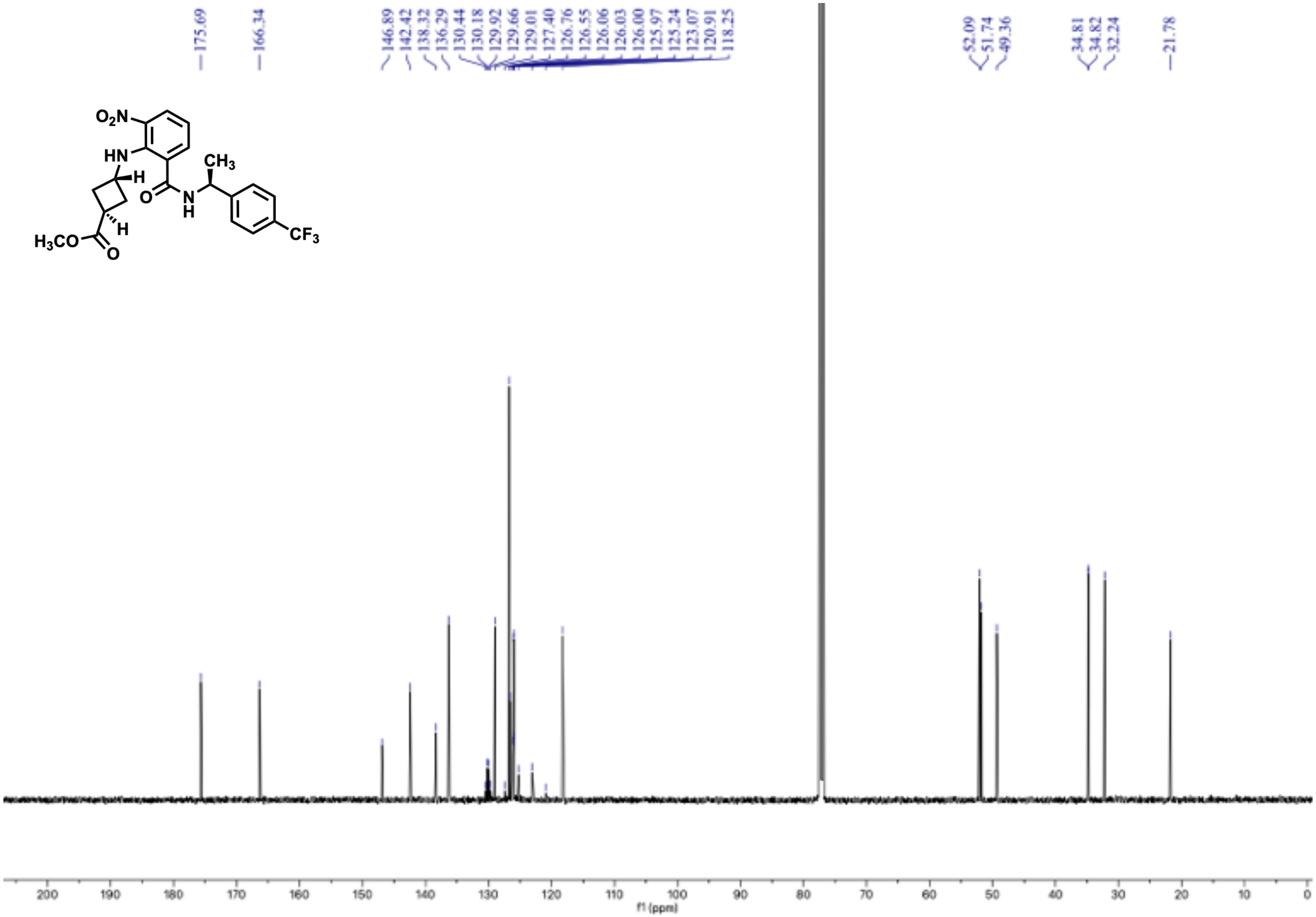

175.69
166.34
146.89
142.42
138.32
136.29
130.44
130.18
129.92
129.66
129.01
127.40
126.76
126.55
126.06
126.03
126.00
125.97
125.24
123.07
120.91
118.25
52.09
51.74
49.36
34.81
34.82
32.24
21.78
$O_2N$
HN
H
$CH_3$
O
N
H
H
$H_3CO$
O
$CF_3$
200 190 180 170 160 150 140 130 120 110 100 90 80 70 60 50 40 30 20 10 0
f1 (ppm)

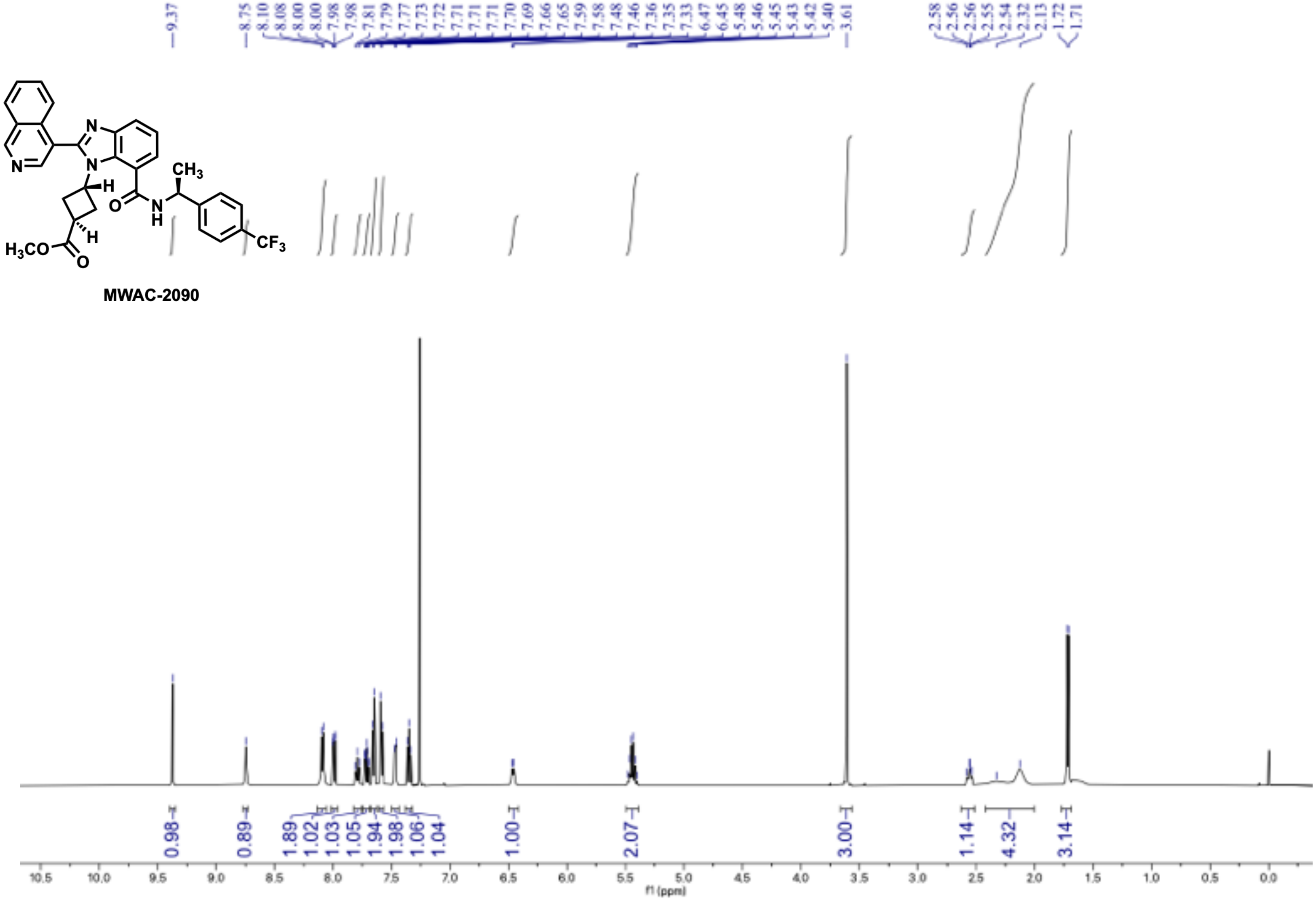

9.37
8.75
8.10
8.08
8.00
8.00
7.98
7.98
7.81
7.79
7.77
7.73
7.72
7.71
7.71
7.71
7.70
7.69
7.66
7.65
7.59
7.58
7.48
7.46
7.36
7.35
7.33
6.47
6.45
5.48
5.46
5.45
5.43
5.42
5.40
3.61
2.58
2.56
2.56
2.55
2.54
2.32
2.13
1.72
1.71
N
N
N
$CH_3$
H
O
N
H
H
$H_3CO$
O
$CF_3$
0.98
0.89
1.89
1.02
1.03
1.05
1.94
1.98
1.06
1.04
1.00
2.07
3.00
1.14
4.32
3.14
10.5
10.0
9.5
9.0
8.5
8.0
7.5
7.0
6.5
6.0
5.5
5.0
4.5
4.0
3.5
3.0
2.5
2.0
1.5
1.0
0.5
0.0
f1 (ppm)


**MWAC-2090**

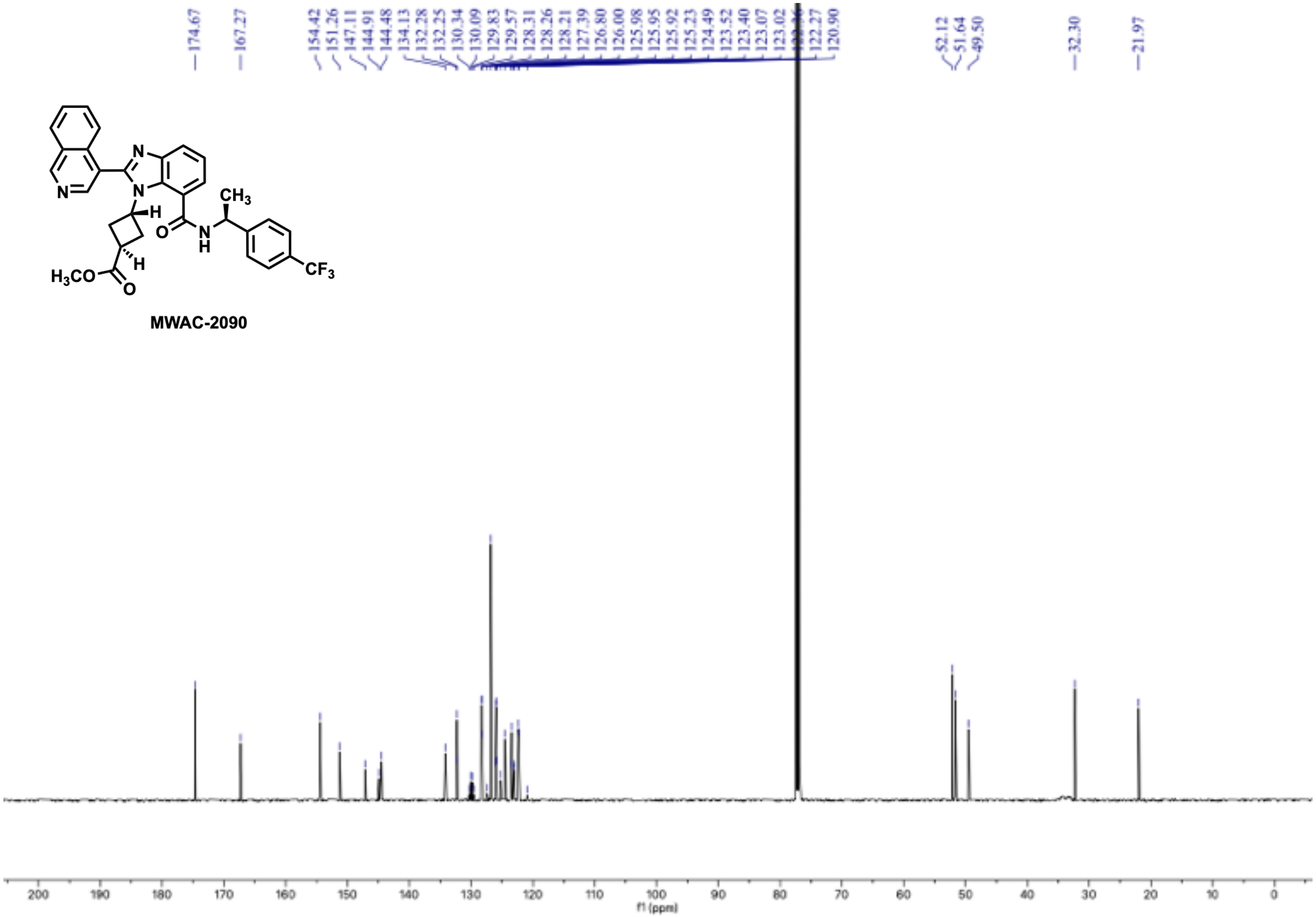

174.67
167.27
154.42
151.26
147.11
144.91
144.48
134.13
132.28
132.25
130.34
130.09
129.83
129.57
128.31
128.26
128.21
127.39
126.80
126.00
125.98
125.95
125.92
125.23
124.49
123.52
123.40
123.07
123.02
122.27
120.90
52.12
51.64
49.50
32.30
21.97
N
N
N
H
$CH_3$
O
N
H
$CF_3$
H
$H_3CO$
O
200 190 180 170 160 150 140 130 120 110 100 90 80 70 60 50 40 30 20 10 0
f1 (ppm)


**MWAC-2090**

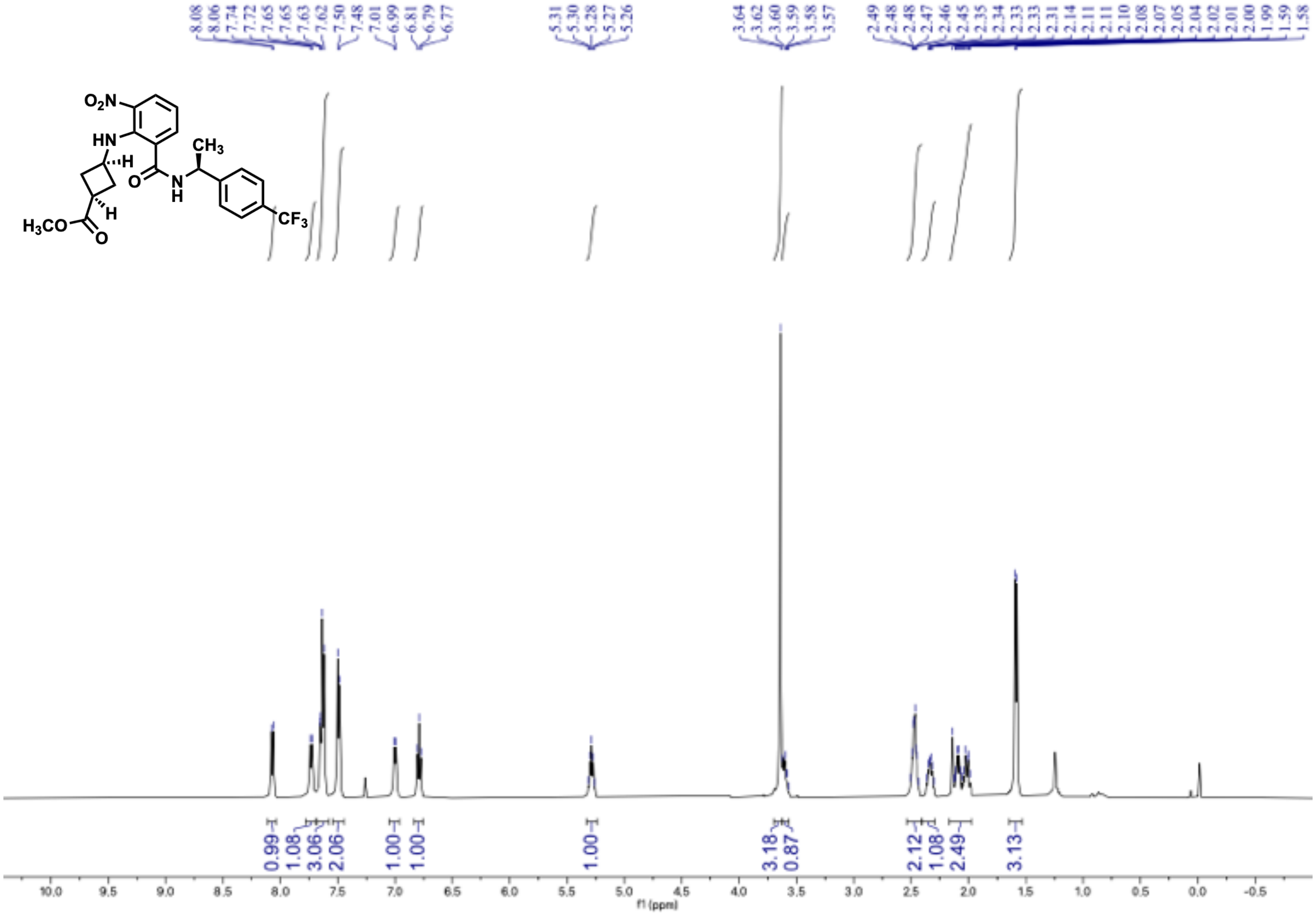

8.08 8.06 7.74 7.72 7.65 7.65 7.63 7.62 7.50 7.48 7.01 6.99 6.81 6.79 6.77
5.31 5.30 5.28 5.27 5.26
3.64 3.62 3.60 3.59 3.58 3.57
2.49 2.48 2.48 2.47 2.46 2.45 2.35 2.34 2.33 2.33 2.31 2.14 2.11 2.11 2.10 2.08 2.07 2.05 2.04 2.02 2.01 2.00 1.99 1.59 1.58
$O_2N$
HN
H
$CH_3$
O
N
H
H
$CF_3$
$H_3CO$
O
0.99 1.08 3.06 2.06 1.00 1.00 1.00 3.18 0.87 2.12 1.08 2.49 3.13
10.0 9.5 9.0 8.5 8.0 7.5 7.0 6.5 6.0 5.5 5.0 4.5 4.0 3.5 3.0 2.5 2.0 1.5 1.0 0.5 0.0 -0.5
f1 (ppm)

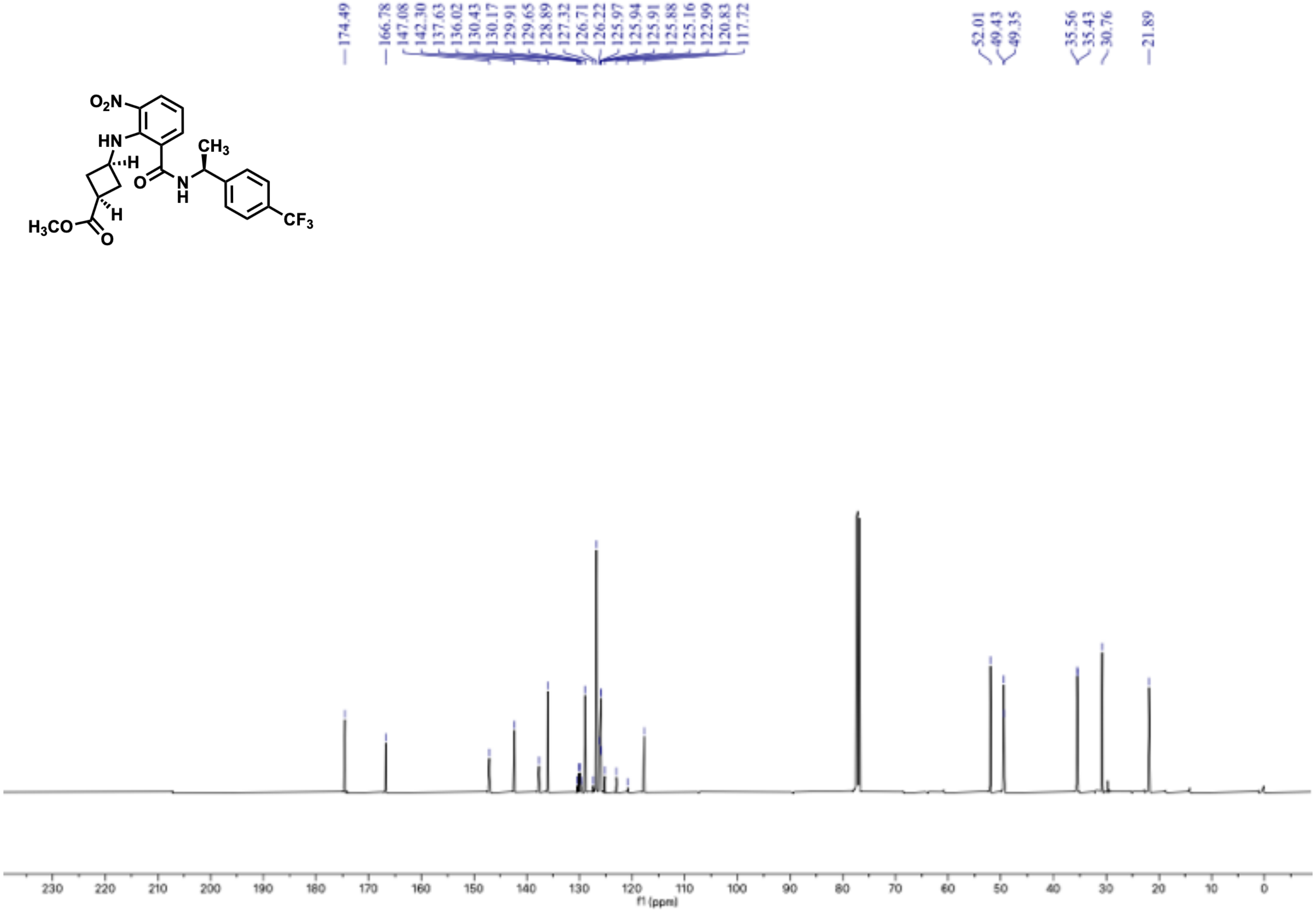

174.49
166.78
147.08
142.30
137.63
136.02
130.43
130.17
129.91
129.65
128.89
127.32
126.71
126.22
125.97
125.94
125.91
125.88
125.16
122.99
120.83
117.72
52.01
49.43
49.35
35.56
35.43
30.76
21.89
$O_2N$
HN
H
$CH_3$
O
N
H
H
$H_3CO$
O
$CF_3$
230 220 210 200 190 180 170 160 150 140 130 120 110 100 90 80 70 60 50 40 30 20 10 0
f1 (ppm)

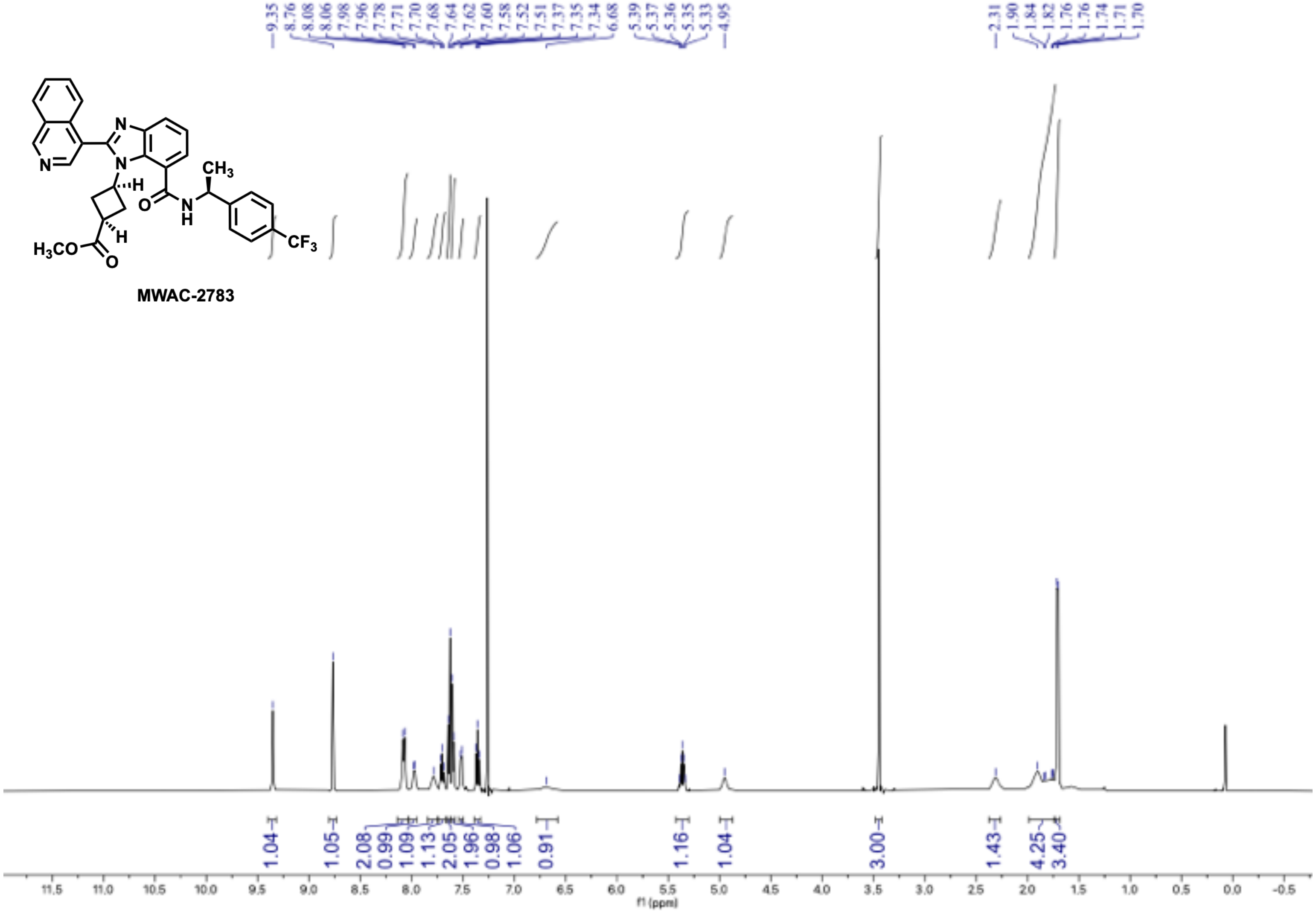

9.35
8.76
8.08
8.06
7.98
7.96
7.78
7.71
7.70
7.68
7.64
7.62
7.60
7.58
7.52
7.51
7.37
7.35
7.34
6.68
5.39
5.37
5.36
5.35
5.33
4.95
2.31
1.90
1.84
1.82
1.76
1.76
1.74
1.71
1.70
N
N
N
$CH_3$
H
O
N
H
$CF_3$
H
$H_3CO$
O
1.04
1.05
2.08
0.99
1.09
1.13
2.05
1.96
0.98
1.06
0.91
1.16
1.04
3.00
1.43
4.25
3.40
11.5 11.0 10.5 10.0 9.5 9.0 8.5 8.0 7.5 7.0 6.5 6.0 5.5 5.0 4.5 4.0 3.5 3.0 2.5 2.0 1.5 1.0 0.5 0.0 -0.5
f1 (ppm)


**MWAC-2783**

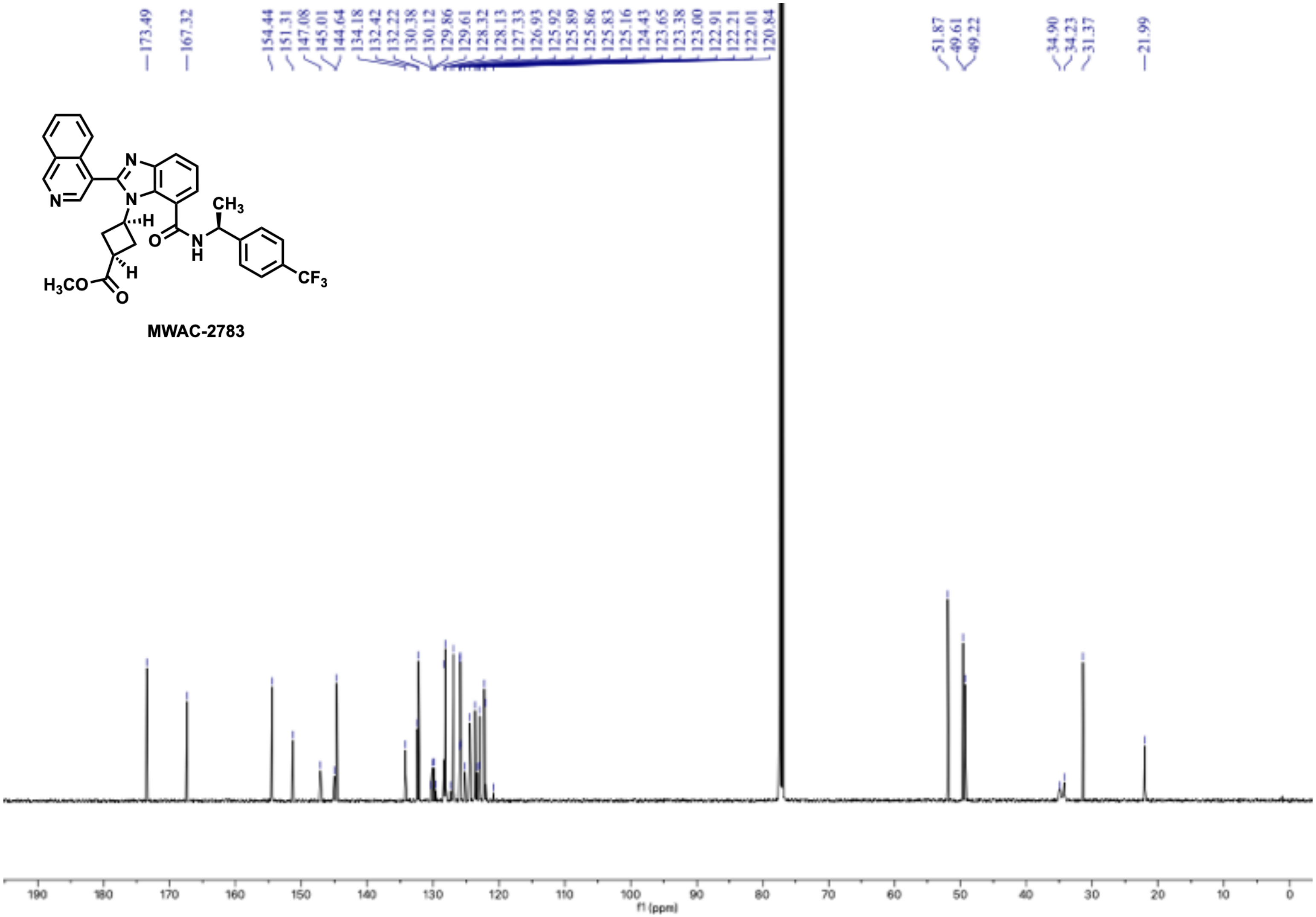

173.49
167.32
154.44
151.31
147.08
145.01
144.64
134.18
132.42
132.22
130.38
130.12
129.86
129.61
128.32
128.13
127.33
126.93
125.92
125.89
125.86
125.83
125.16
124.43
123.65
123.38
123.00
122.91
122.21
122.01
120.84
51.87
49.61
49.22
34.90
34.23
31.37
21.99
N
N
N
H
H
$CH_3$
O
N
H
$CF_3$
$H_3CO$
O
190 180 170 160 150 140 130 120 110 100 90 80 70 60 50 40 30 20 10 0
f1 (ppm)


**MWAC-2783**

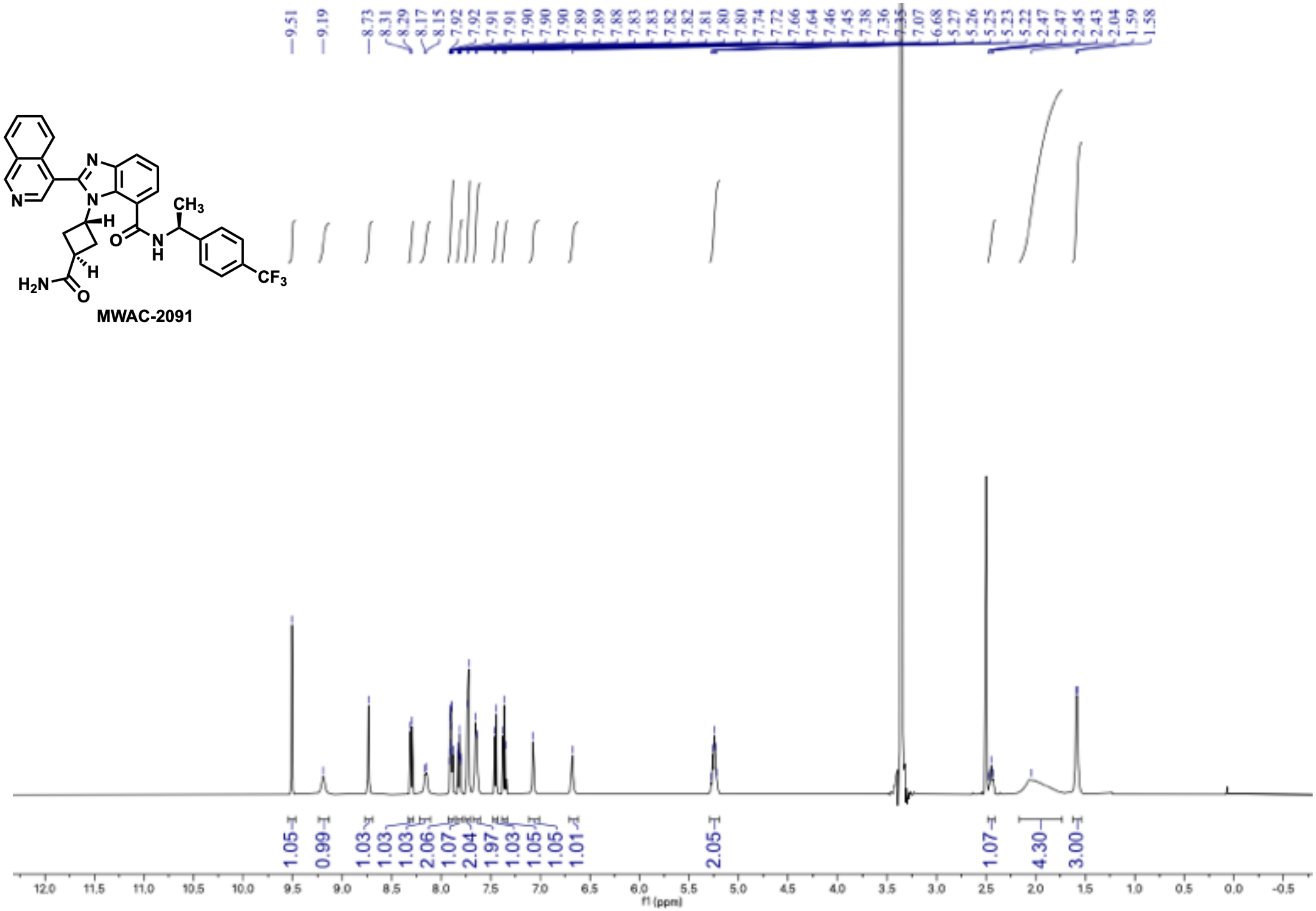

N
N
N
H
CH$_3$
O
N
H
H
H$_2$N
O
CF$_3$
9.51
9.19
8.73
8.31
8.29
8.17
8.15
7.92
7.92
7.91
7.91
7.90
7.90
7.90
7.89
7.89
7.88
7.83
7.83
7.82
7.82
7.81
7.80
7.80
7.74
7.72
7.66
7.64
7.46
7.45
7.38
7.36
7.35
7.07
6.68
5.27
5.26
5.25
5.23
5.22
2.47
2.47
2.45
2.43
2.04
1.59
1.58
1.05
0.99
1.03
1.03
1.03
2.06
1.07
2.04
1.97
1.03
1.05
1.05
1.01
2.05
1.07
4.30
3.00
12.0 11.5 11.0 10.5 10.0 9.5 9.0 8.5 8.0 7.5 7.0 6.5 6.0 5.5 5.0 4.5 4.0 3.5 3.0 2.5 2.0 1.5 1.0 0.5 0.0 -0.5
f1 (ppm)


**MWAC-2091**

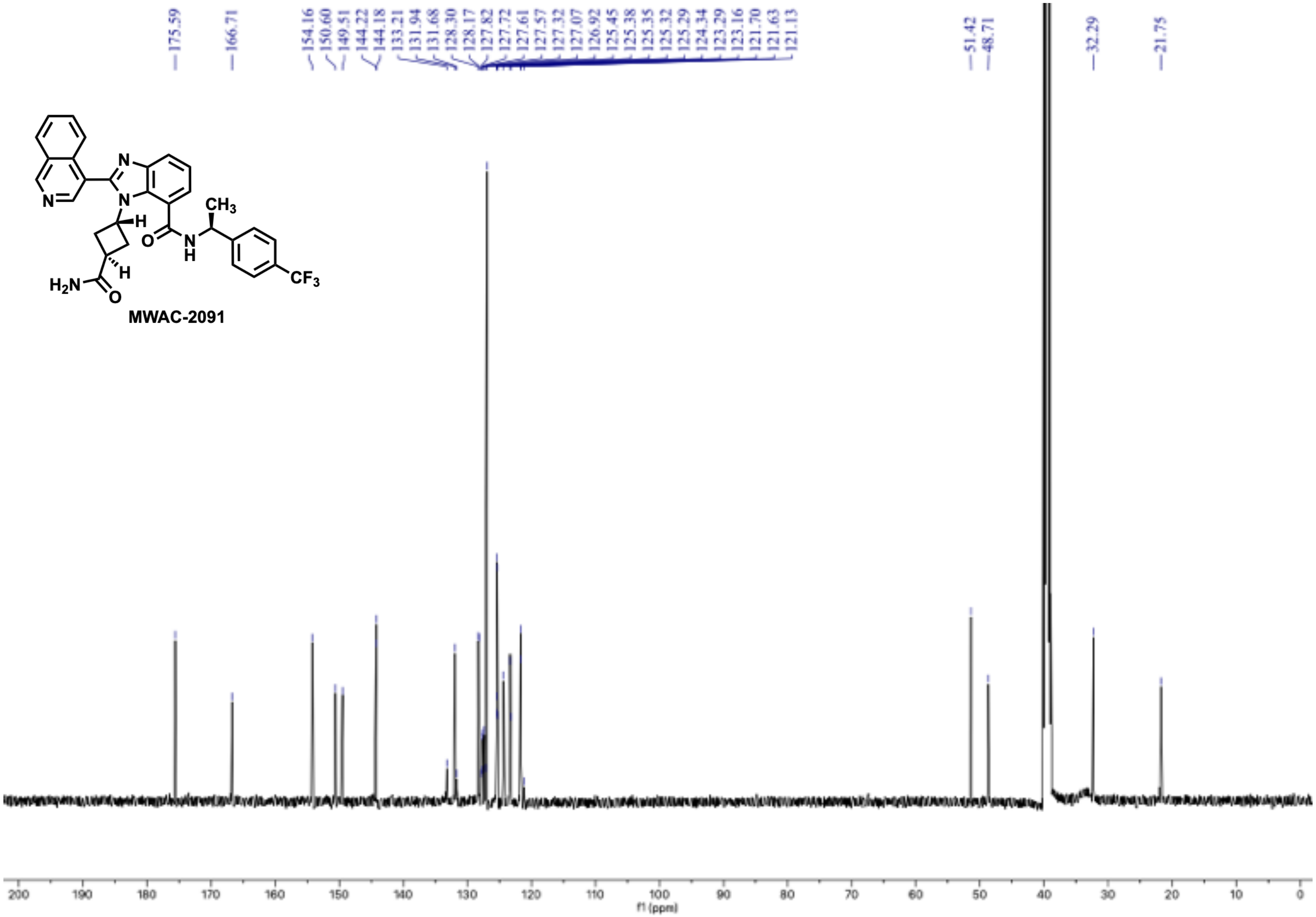

175.59
166.71
154.16
150.60
149.51
144.22
144.18
133.21
131.94
131.68
128.30
128.17
127.82
127.72
127.61
127.57
127.32
127.07
126.92
125.45
125.38
125.35
125.32
125.29
124.34
123.29
123.16
121.70
121.63
121.13
51.42
48.71
32.29
21.75
N
N
N
H
$CH_3$
O
N
H
H
$H_2N$
O
$CF_3$
MWAC-2091
200 190 180 170 160 150 140 130 120 110 100 90 80 70 60 50 40 30 20 10 0
f1 (ppm)

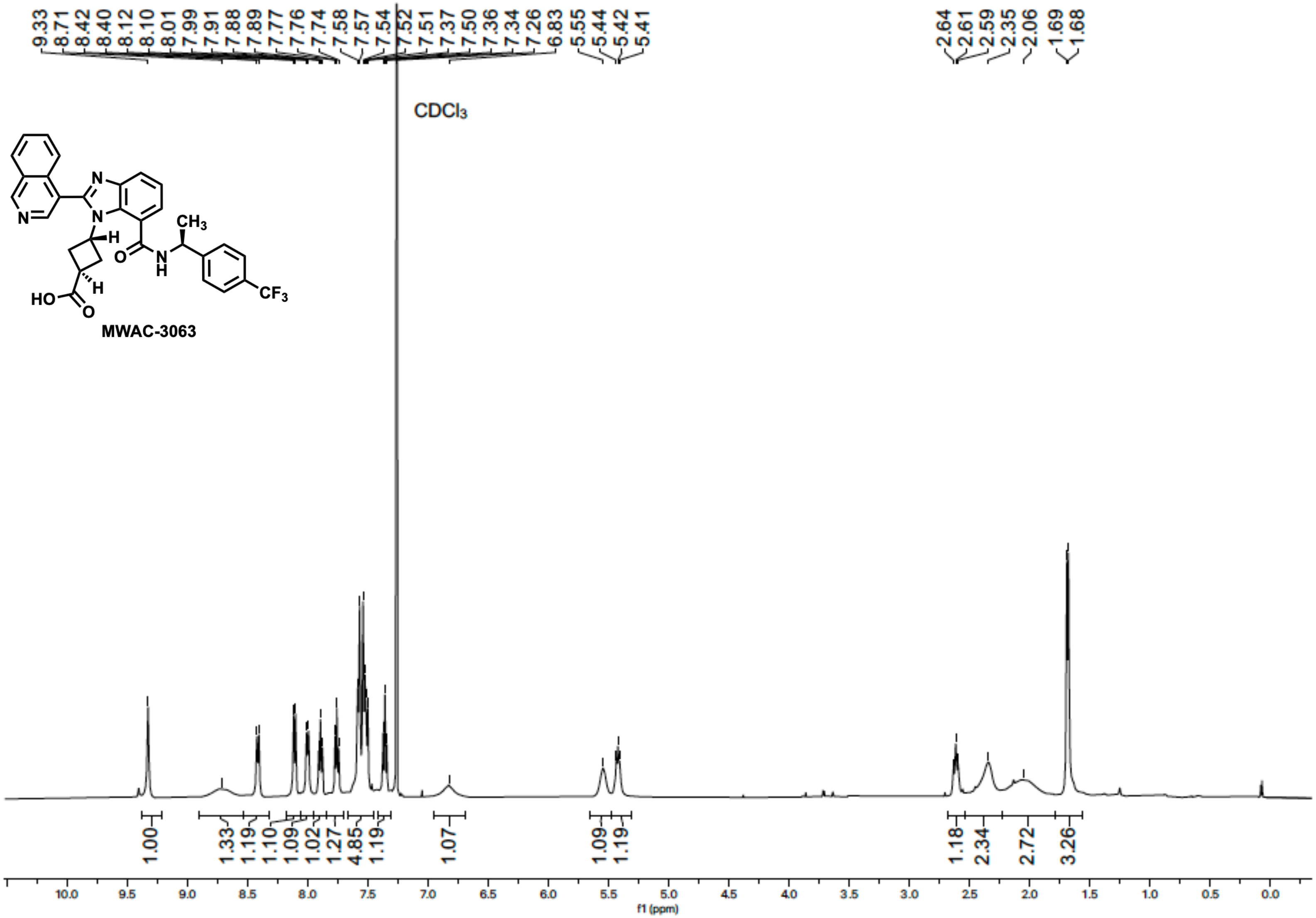

9.33
8.71
8.42
8.40
8.12
8.10
8.01
7.99
7.91
7.88
7.89
7.77
7.76
7.74
7.58
7.57
7.54
7.52
7.51
7.37
7.50
7.36
7.34
7.26
6.83
5.55
5.44
5.42
5.41
2.64
2.61
2.59
2.35
2.06
1.69
1.68
$CDCl_3$
N
N
N
H
$CH_3$
O
N
H
$CF_3$
H
HO
O
MWAC-3063
1.00
1.33
1.19
1.10
1.09
1.02
1.27
4.85
1.19
1.07
1.09
1.19
1.18
2.34
2.72
3.26
10.0
9.5
9.0
8.5
8.0
7.5
7.0
6.5
6.0
5.5
5.0
4.5
4.0
3.5
3.0
2.5
2.0
1.5
1.0
0.5
0.0
f1 (ppm)

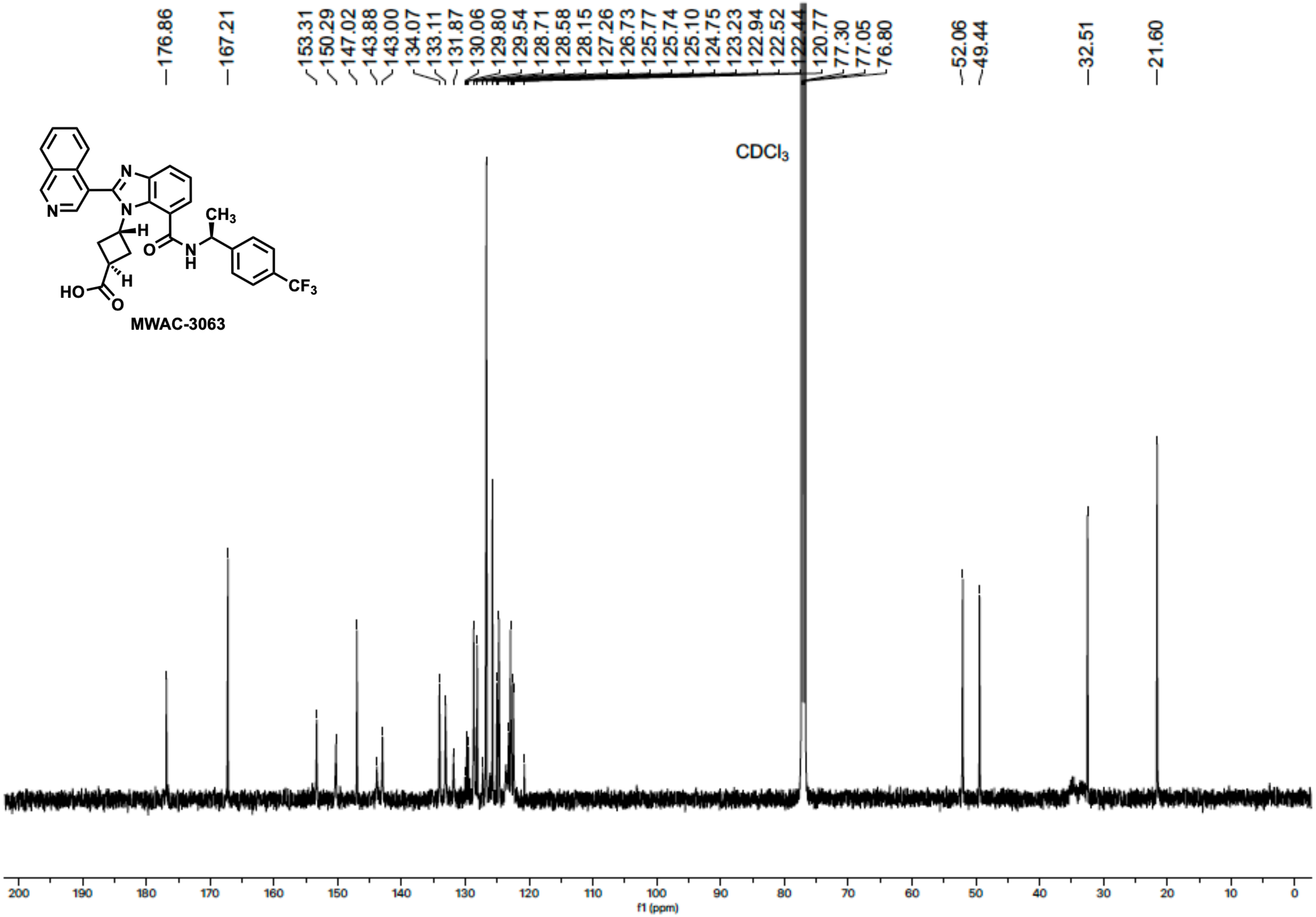

176.86
167.21
153.31
150.29
147.02
143.88
143.00
134.07
133.11
131.87
130.06
129.80
129.54
128.71
128.58
128.15
127.26
126.73
125.77
125.74
125.10
124.75
123.23
122.94
122.52
122.44
120.77
77.30
77.05
76.80
52.06
49.44
32.51
21.60
$CDCl_3$
N
N
N
H
$CH_3$
O
N
H
$CF_3$
H
HO
O
MWAC-3063
200 190 180 170 160 150 140 130 120 110 100 90 80 70 60 50 40 30 20 10 0
f1 (ppm)

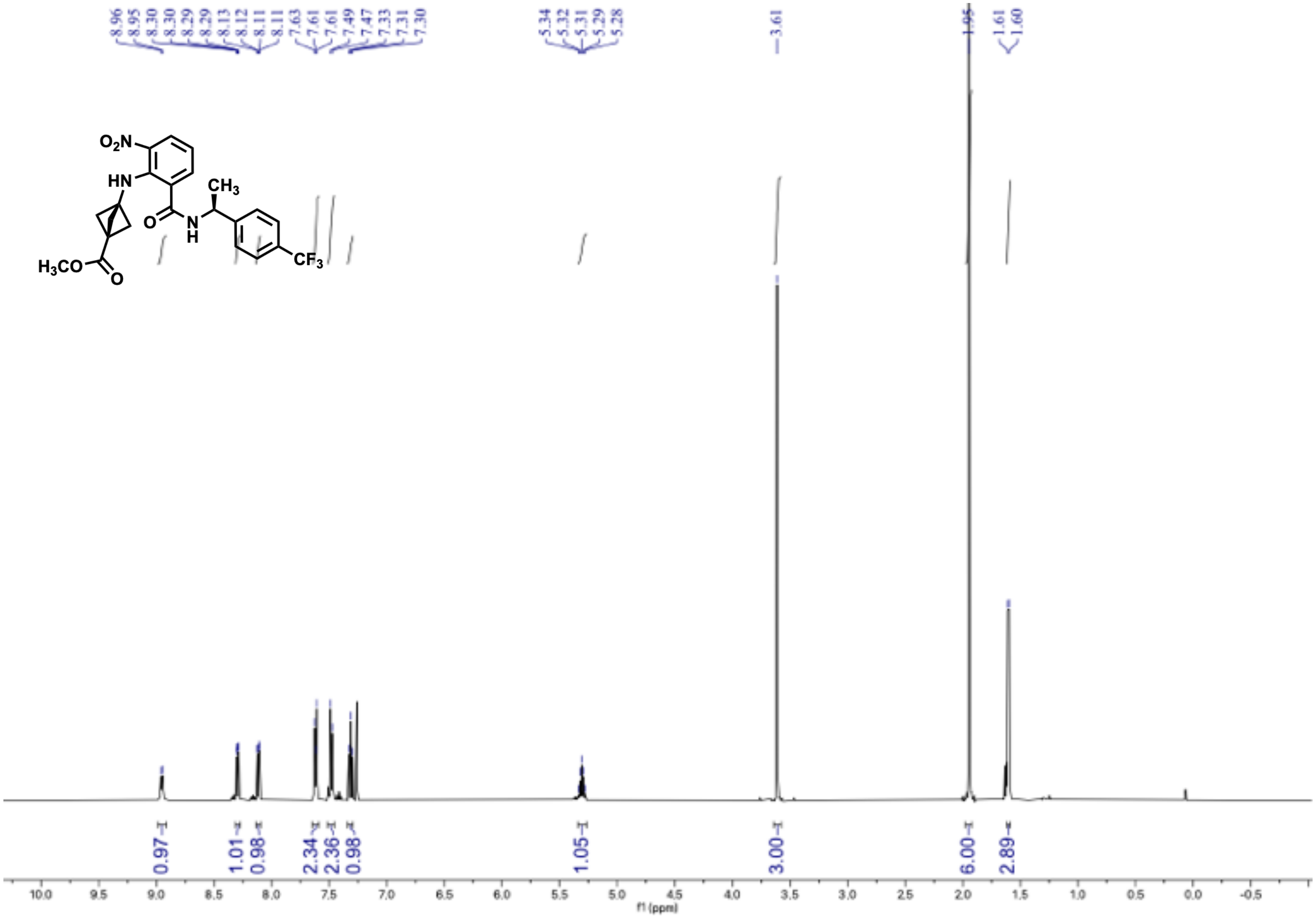

8.96
8.95
8.30
8.30
8.29
8.29
8.13
8.12
8.11
8.11
7.63
7.61
7.61
7.49
7.47
7.33
7.31
7.30
5.34
5.32
5.31
5.29
5.28
3.61
1.95
1.61
1.60
$O_2N$
HN
$CH_3$
O
N
H
$CF_3$
$H_3CO$
O
0.97
1.01
0.98
2.34
2.36
0.98
1.05
3.00
6.00
2.89
10.0
9.5
9.0
8.5
8.0
7.5
7.0
6.5
6.0
5.5
5.0
4.5
4.0
3.5
3.0
2.5
2.0
1.5
1.0
0.5
0.0
-0.5
f1 (ppm)

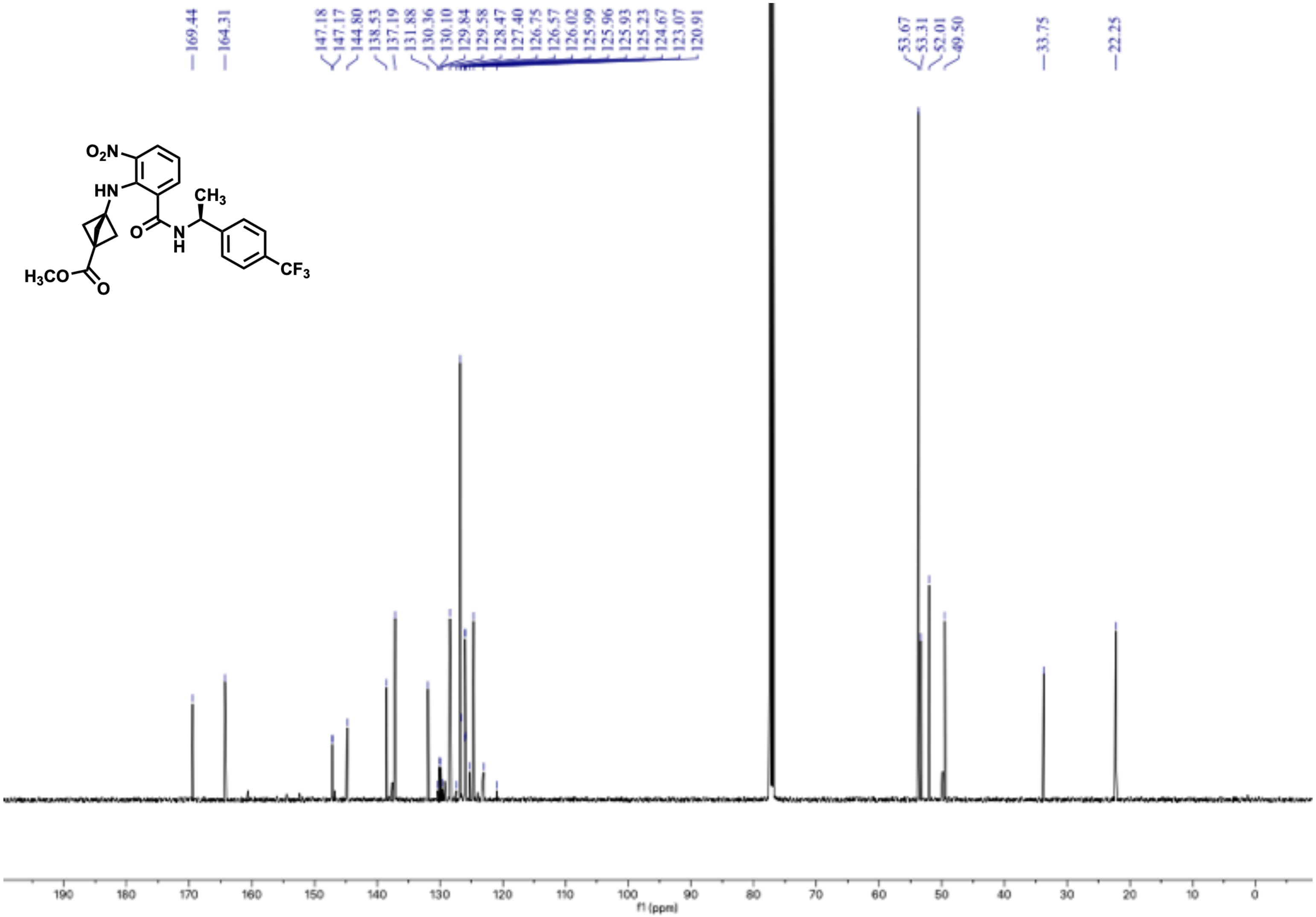

169.44
164.31
147.18
147.17
144.80
138.53
137.19
131.88
130.36
130.10
129.84
129.58
128.47
127.40
126.75
126.57
126.02
125.99
125.96
125.93
125.23
124.67
123.07
120.91
53.67
53.31
52.01
49.50
33.75
22.25
$O_2N$
HN
$CH_3$
O
N
H
$CF_3$
$H_3CO$
O
190 180 170 160 150 140 130 120 110 100 90 80 70 60 50 40 30 20 10 0
f1 (ppm)

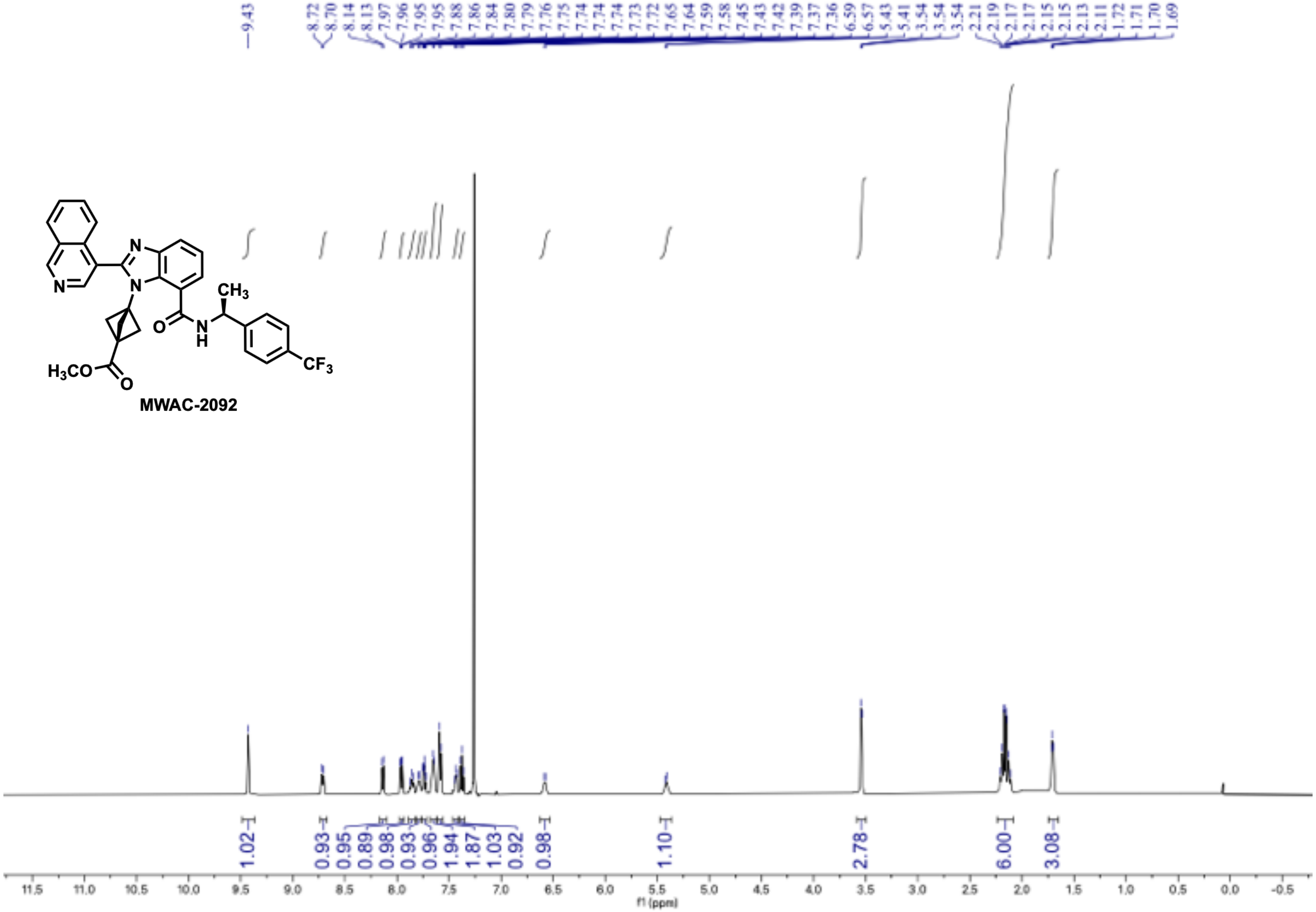

9.43 8.72 8.70 8.14 8.13 7.97 7.96 7.95 7.95 7.88 7.86 7.84 7.80 7.79 7.76 7.75 7.74 7.74 7.74 7.73 7.72 7.65 7.64 7.59 7.58 7.45 7.43 7.42 7.39 7.37 7.36 6.59 6.57 5.43 5.41 3.54 3.54 3.54 2.21 2.19 2.17 2.17 2.15 2.15 2.13 2.11 1.72 1.71 1.70 1.69
N
N
N
$CH_3$
O
N
H
$CF_3$
$H_3CO$
O
MWAC-2092
1.02 0.93 0.95 0.89 0.98 0.93 0.96 1.94 1.87 1.03 0.92 0.98 1.10 2.78 6.00 3.08
11.5 11.0 10.5 10.0 9.5 9.0 8.5 8.0 7.5 7.0 6.5 6.0 5.5 5.0 4.5 4.0 3.5 3.0 2.5 2.0 1.5 1.0 0.5 0.0 -0.5
f1 (ppm)

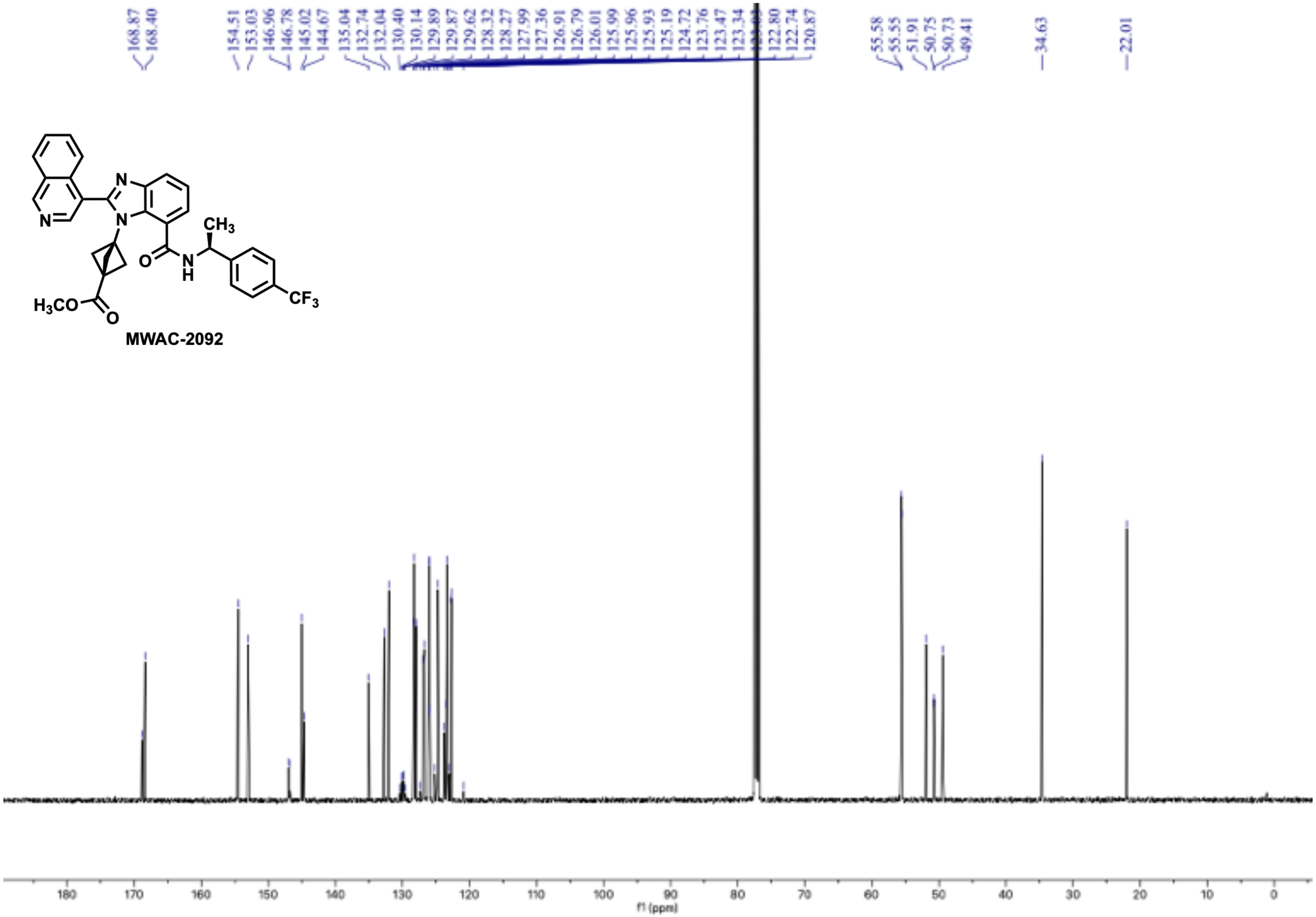

168.87
168.40
154.51
153.03
146.96
146.78
145.02
144.67
135.04
132.74
132.04
130.40
130.14
129.89
129.87
129.62
128.32
128.27
127.99
127.36
126.91
126.79
126.01
125.99
125.96
125.93
125.19
124.72
123.76
123.47
123.34
122.80
122.74
120.87
55.58
55.55
51.91
50.75
50.73
49.41
34.63
22.01
N
N
N
$CH_3$
O
N
H
$CF_3$
$H_3CO$
O
MWAC-2092
180 170 160 150 140 130 120 110 100 90 80 70 60 50 40 30 20 10 0
f1 (ppm)

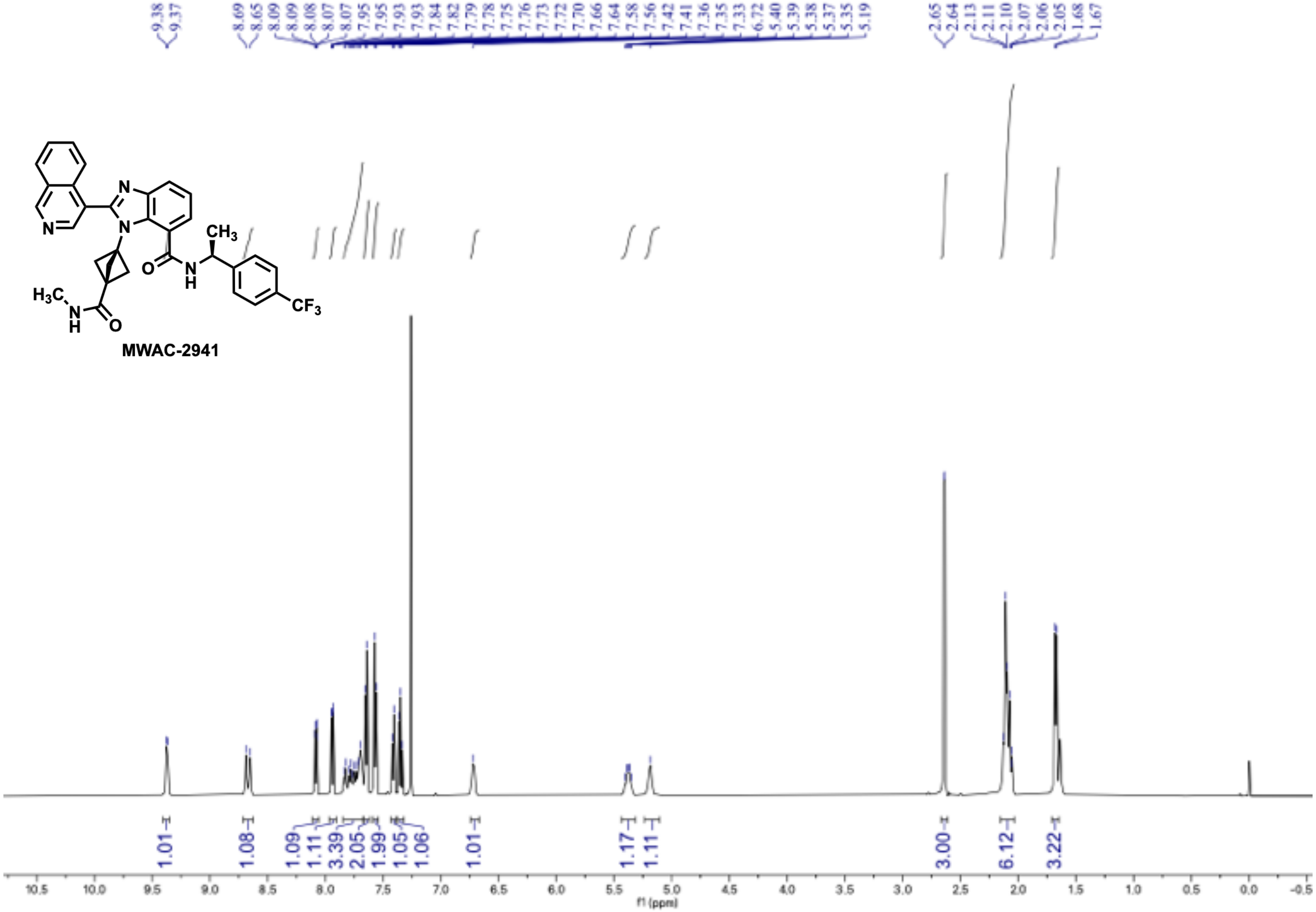

9.38 9.37 8.69 8.65 8.09 8.09 8.08 8.07 8.07 7.95 7.95 7.93 7.93 7.84 7.82 7.79 7.78 7.75 7.76 7.73 7.72 7.70 7.66 7.64 7.58 7.56 7.42 7.41 7.36 7.35 7.33 6.72 5.40 5.39 5.38 5.37 5.35 5.19 2.65 2.64 2.13 2.11 2.10 2.07 2.06 2.05 1.68 1.67
N
N
N
$CH_3$
O
N
H
$CF_3$
$H_3C$
N
H
O
MWAC-2941
1.01 1.08 1.09 1.11 3.39 2.05 1.99 1.05 1.06 1.01 1.17 1.11 3.00 6.12 3.22
10.5 10.0 9.5 9.0 8.5 8.0 7.5 7.0 6.5 6.0 5.5 5.0 4.5 4.0 3.5 3.0 2.5 2.0 1.5 1.0 0.5 0.0 -0.5
f1 (ppm)

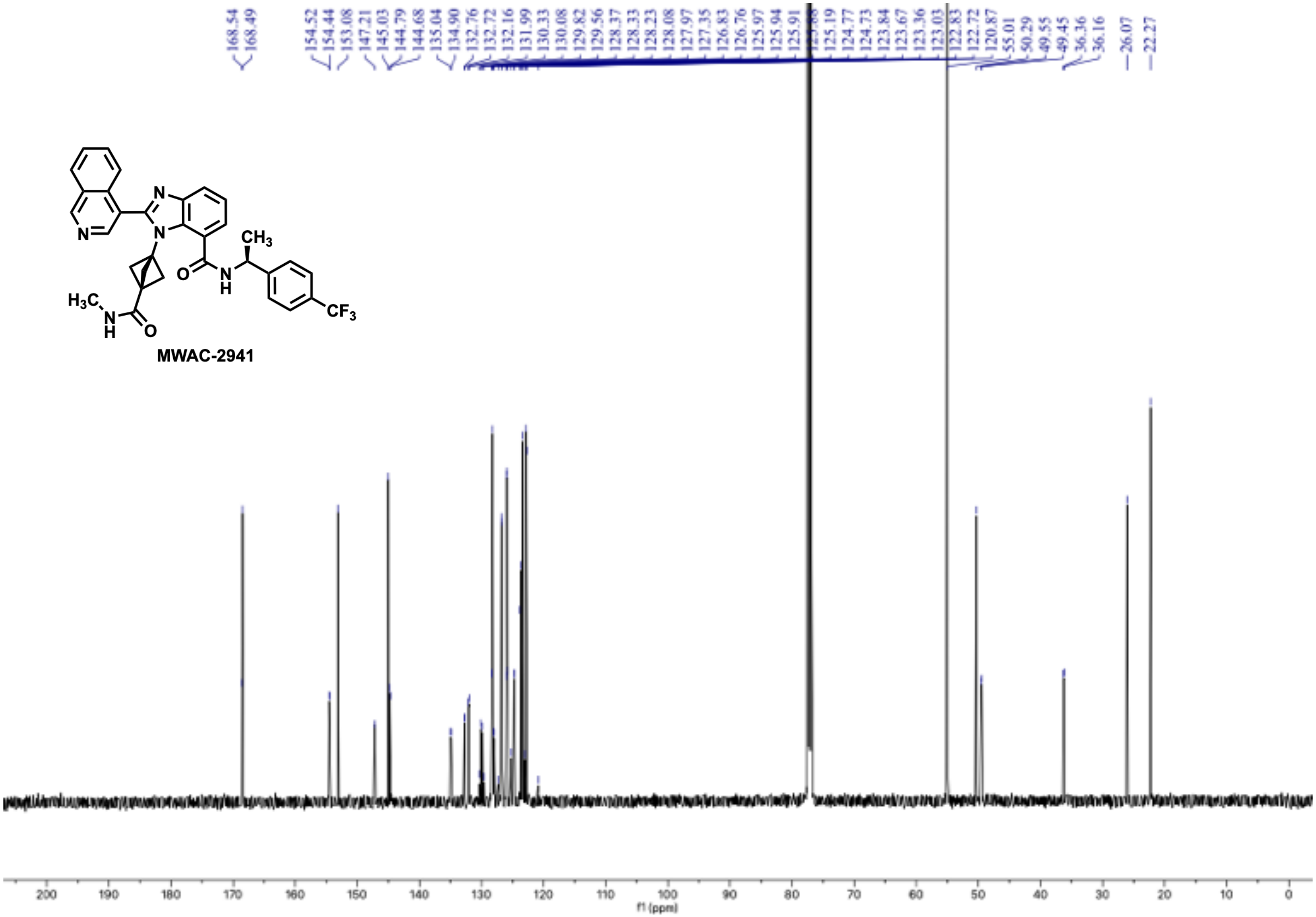

168.54
168.49
154.52
154.44
153.08
147.21
145.03
144.79
144.68
135.04
134.90
132.76
132.72
132.16
131.99
130.33
130.08
129.82
129.56
128.37
128.33
128.23
128.08
127.97
127.35
126.83
126.76
125.97
125.94
125.91
125.88
125.19
124.77
124.73
123.84
123.67
123.36
123.03
122.83
122.72
120.87
55.01
50.29
49.55
49.45
36.36
36.16
26.07
22.27
N
N
N
$CH_3$
O
N
H
$CF_3$
$H_3C$
N
H
O
MWAC-2941
200 190 180 170 160 150 140 130 120 110 100 90 80 70 60 50 40 30 20 10 0
f1 (ppm)

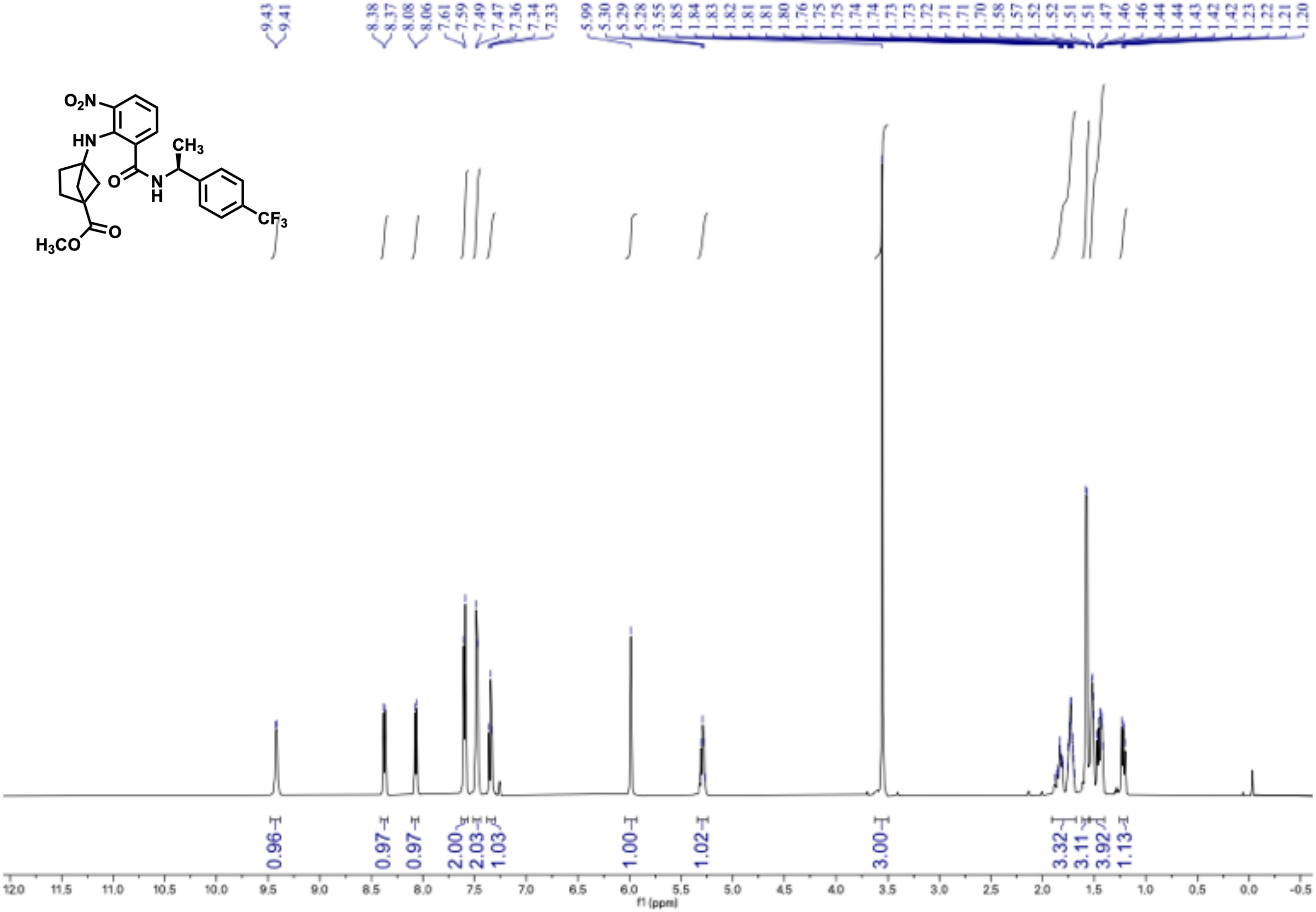

9.43 9.41 8.38 8.37 8.08 8.06 7.61 7.59 7.49 7.47 7.36 7.34 7.33
5.99 5.30 5.29 5.28 3.55 1.85 1.84 1.83 1.82 1.81 1.81 1.80 1.76 1.75 1.75 1.74 1.74 1.73 1.73 1.72 1.71 1.71 1.70 1.58 1.57 1.52 1.52 1.51 1.51 1.47 1.46 1.46 1.44 1.44 1.43 1.42 1.42 1.23 1.22 1.21 1.20
$O_2N$
HN
$CH_3$
O
N
H
$CF_3$
O
$H_3CO$
0.96 0.97 0.97 2.00 2.03 1.03 1.00 1.02 3.00 3.32 3.11 3.92 1.13
12.0 11.5 11.0 10.5 10.0 9.5 9.0 8.5 8.0 7.5 7.0 6.5 6.0 5.5 5.0 4.5 4.0 3.5 3.0 2.5 2.0 1.5 1.0 0.5 0.0 -0.5
f1 (ppm)

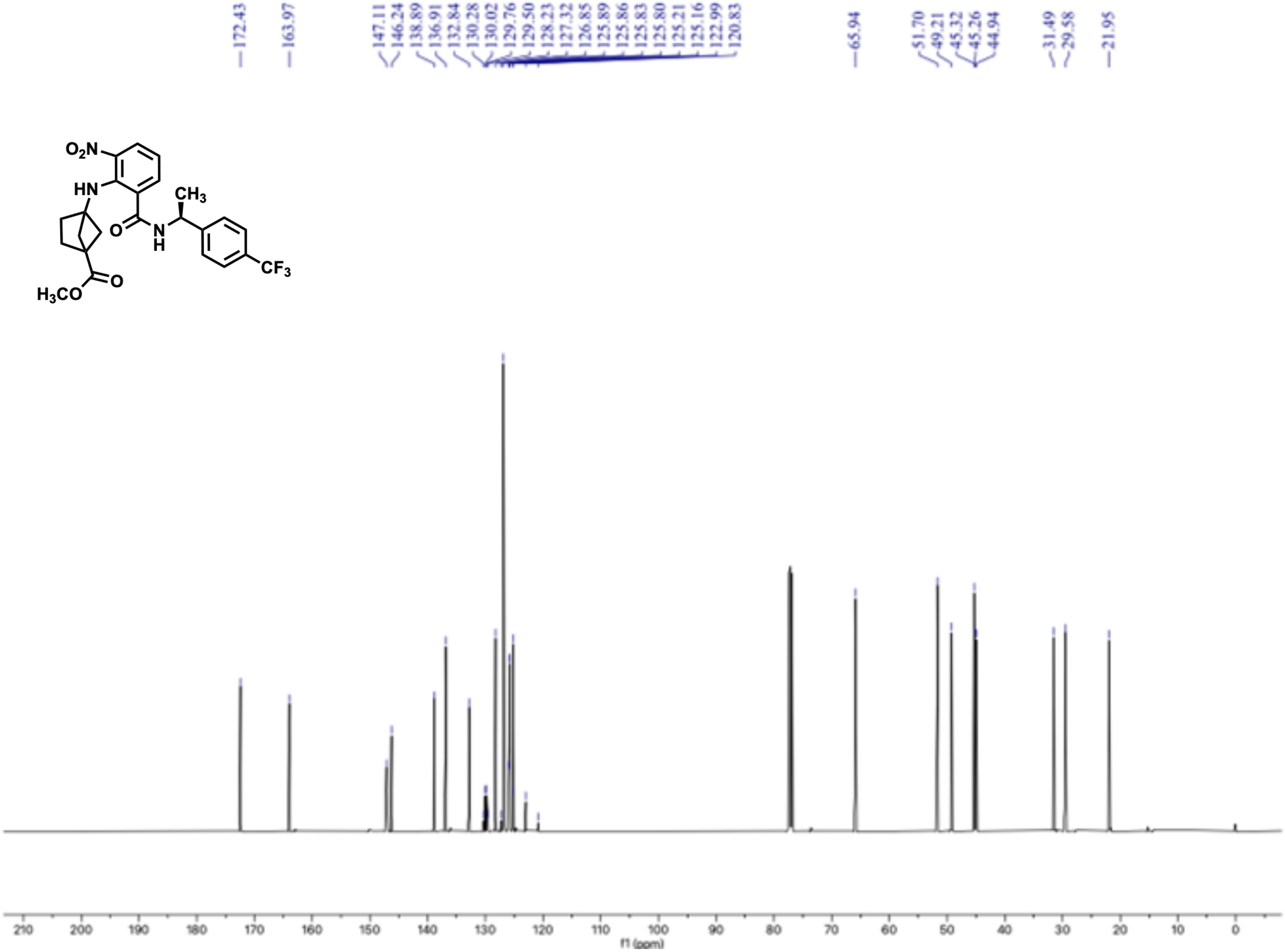

172.43
163.97
147.11
146.24
138.89
136.91
132.84
130.28
130.02
129.76
129.50
128.23
127.32
126.85
125.89
125.86
125.83
125.80
125.21
125.16
122.99
120.83
65.94
51.70
49.21
45.32
45.26
44.94
31.49
29.58
21.95
$O_2N$
HN
$CH_3$
O
N
H
$CF_3$
O
$H_3CO$
210 200 190 180 170 160 150 140 130 120 110 100 90 80 70 60 50 40 30 20 10 0
f1 (ppm)

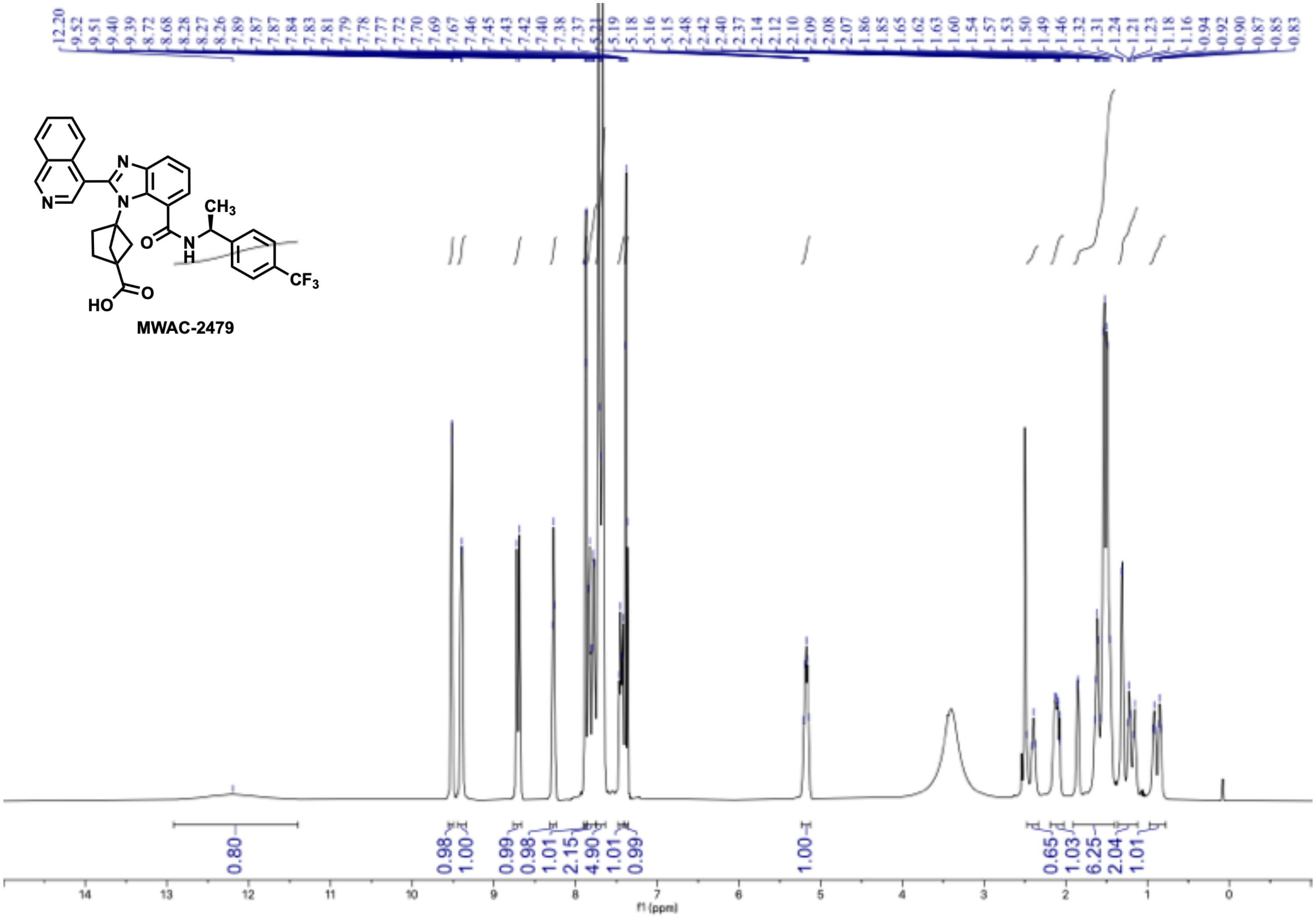

12.20 9.52 9.51 9.40 9.39 8.72 8.68 8.28 8.27 8.26 7.89 7.87 7.87 7.84 7.83 7.81 7.79 7.78 7.77 7.72 7.70 7.69 7.67 7.46 7.45 7.43 7.42 7.40 7.38 7.37 5.21 5.19 5.18 5.16 5.15 2.48 2.42 2.40 2.37 2.14 2.12 2.10 2.09 2.08 2.07 1.86 1.85 1.65 1.62 1.63 1.60 1.54 1.57 1.53 1.50 1.49 1.46 1.32 1.31 1.24 1.21 1.23 1.18 1.16 0.94 0.92 0.90 0.87 0.85 0.83
N
N
N
$CH_3$
O
N
H
$CF_3$
O
HO
MWAC-2479
0.80 0.98 1.00 0.99 0.98 1.01 2.15 4.90 1.01 0.99 1.00 0.65 1.03 6.25 2.04 1.01
14 13 12 11 10 9 8 7 6 5 4 3 2 1 0
f1 (ppm)

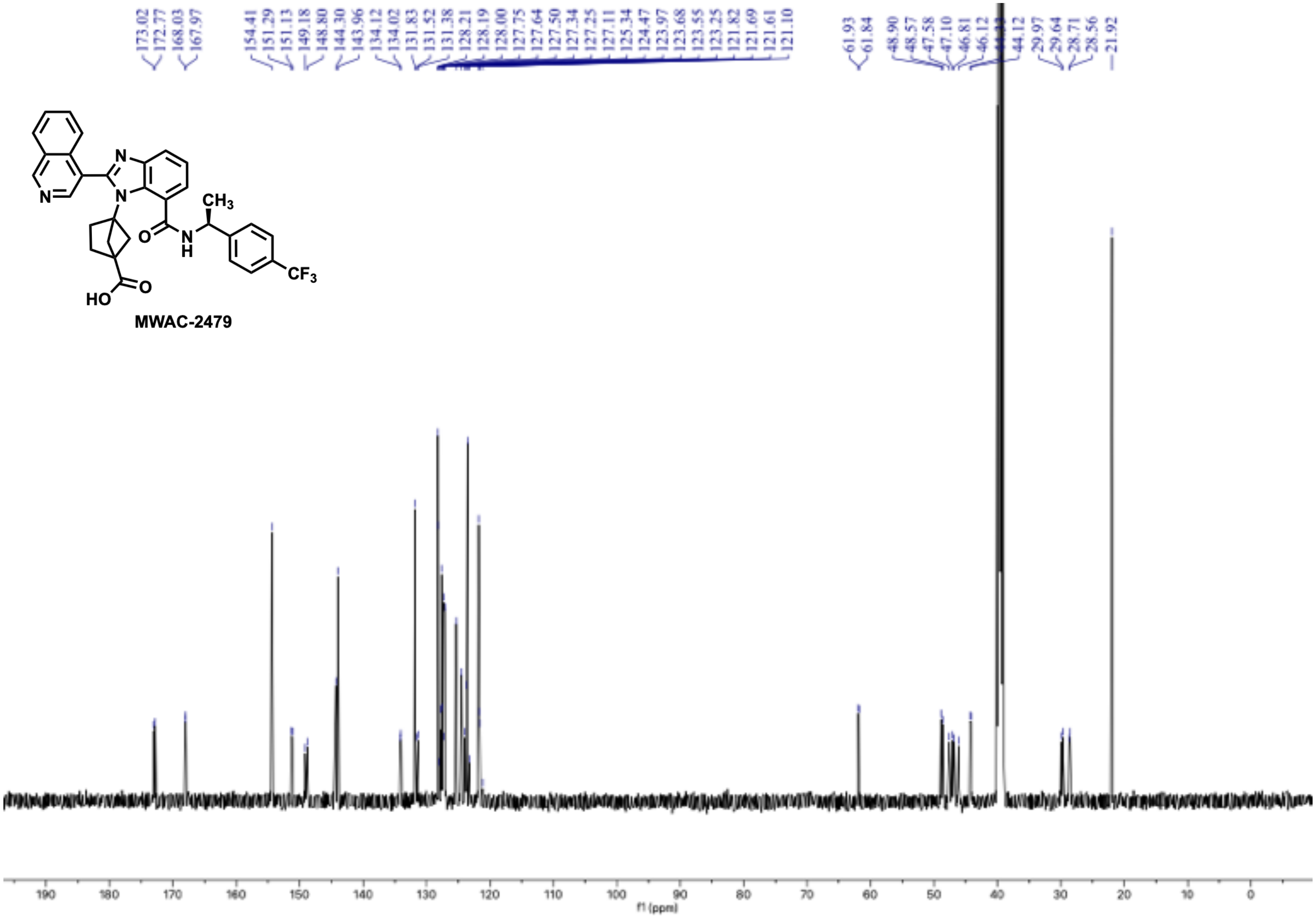

173.02
172.77
168.03
167.97
154.41
151.29
151.13
149.18
148.80
144.30
143.96
134.12
134.02
131.83
131.52
131.38
128.21
128.19
128.00
127.75
127.64
127.50
127.34
127.25
127.11
125.34
124.47
123.97
123.68
123.55
123.25
121.82
121.69
121.61
121.10
61.93
61.84
48.90
48.57
47.58
47.10
46.81
46.12
44.12
29.97
29.64
28.71
28.56
21.92
N
N
N
$CH_3$
O
N
H
$CF_3$
O
HO
190 180 170 160 150 140 130 120 110 100 90 80 70 60 50 40 30 20 10 0
f1 (ppm)


**MWAC-2479**

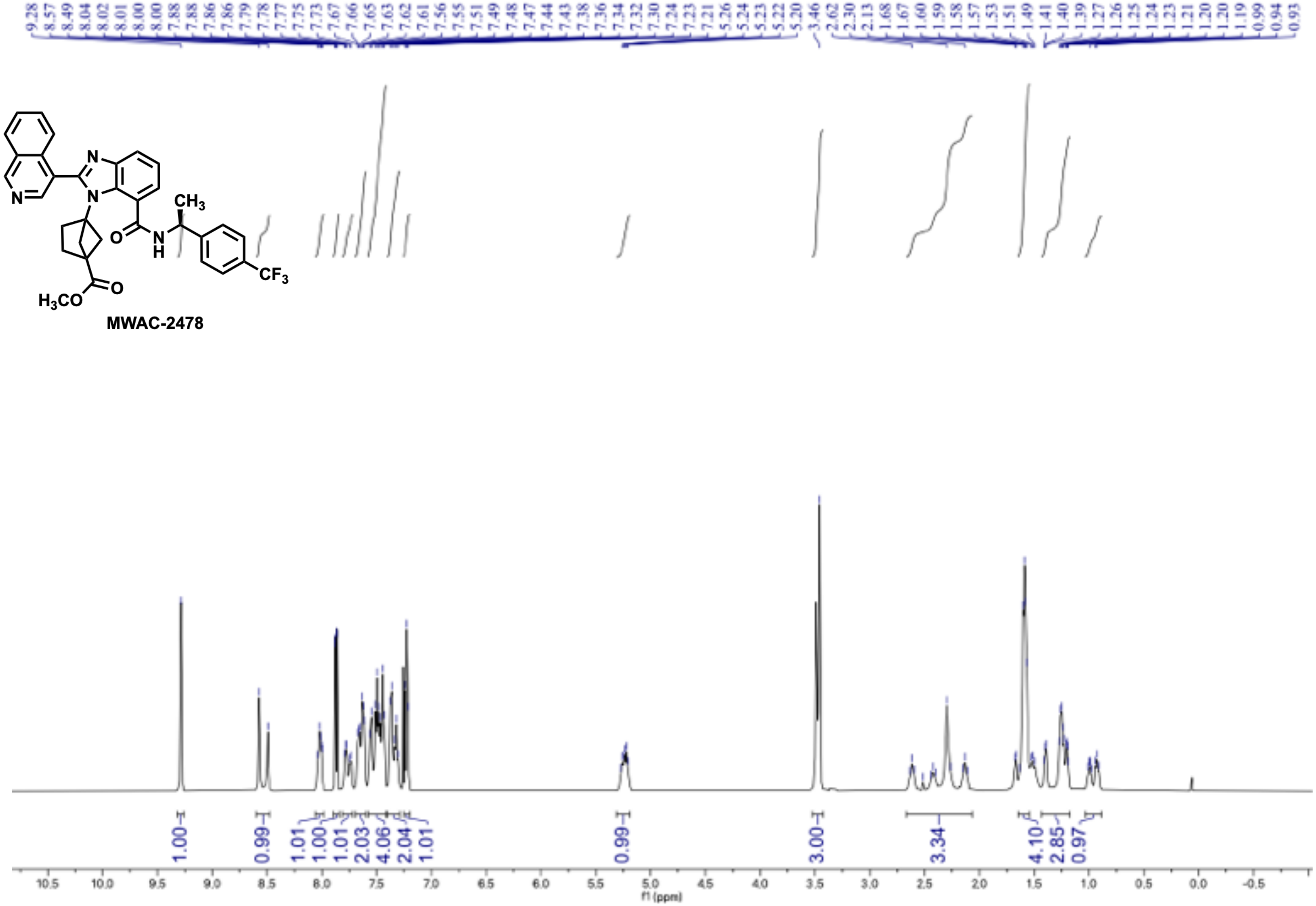

9.28 8.57 8.49 8.04 8.02 8.01 8.00 8.00 7.88 7.88 7.86 7.86 7.79 7.78 7.77 7.75 7.73 7.67 7.66 7.65 7.63 7.62 7.61 7.56 7.55 7.51 7.49 7.48 7.47 7.44 7.43 7.38 7.36 7.34 7.32 7.30 7.24 7.23 7.21 5.26 5.24 5.23 5.22 5.20 3.46 2.62 2.30 2.13 1.68 1.67 1.60 1.59 1.58 1.57 1.53 1.51 1.49 1.41 1.40 1.39 1.27 1.26 1.25 1.24 1.23 1.21 1.20 1.20 1.19 0.99 0.94 0.93
N
N
N
$CH_3$
O
NH
$CF_3$
O
$H_3CO$
1.00 0.99 1.01 1.00 1.01 2.03 4.06 2.04 1.01 0.99 3.00 3.34 4.10 2.85 0.97
10.5 10.0 9.5 9.0 8.5 8.0 7.5 7.0 6.5 6.0 5.5 5.0 4.5 4.0 3.5 3.0 2.5 2.0 1.5 1.0 0.5 0.0 -0.5
f1 (ppm)


**MWAC-2478**

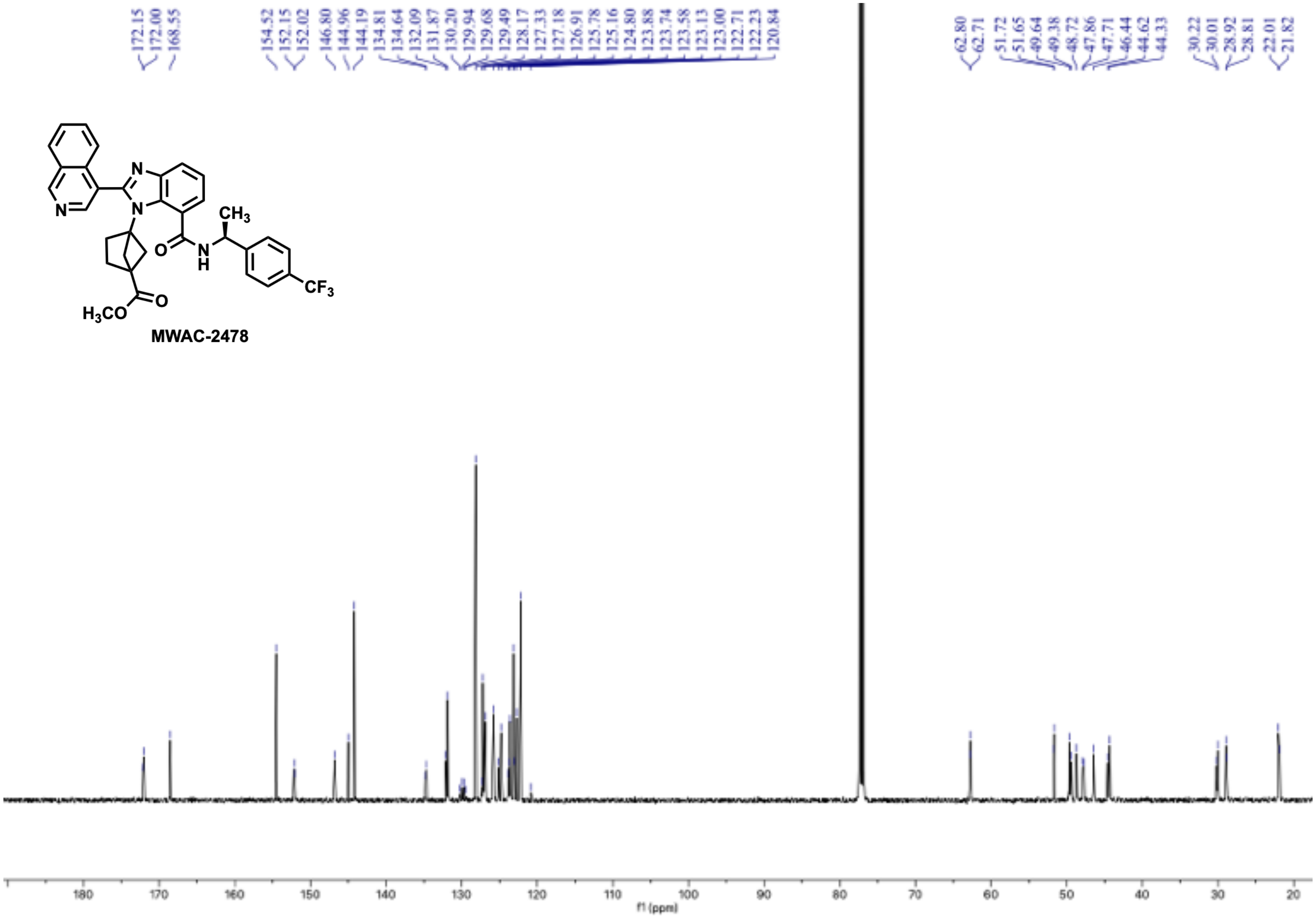

172.15
172.00
168.55
154.52
152.15
152.02
146.80
144.96
144.19
134.81
134.64
132.09
131.87
130.20
129.94
129.68
129.49
128.17
127.33
127.18
126.91
125.78
125.16
124.80
123.88
123.74
123.58
123.13
123.00
122.71
122.23
120.84
62.80
62.71
51.72
51.65
49.64
49.38
48.72
47.86
47.71
46.44
44.62
44.33
30.22
30.01
28.92
28.81
22.01
21.82
N
N
N
$CH_3$
O
N
H
$CF_3$
O
$H_3CO$
MWAC-2478
180 170 160 150 140 130 120 110 100 90 80 70 60 50 40 30 20
f1 (ppm)

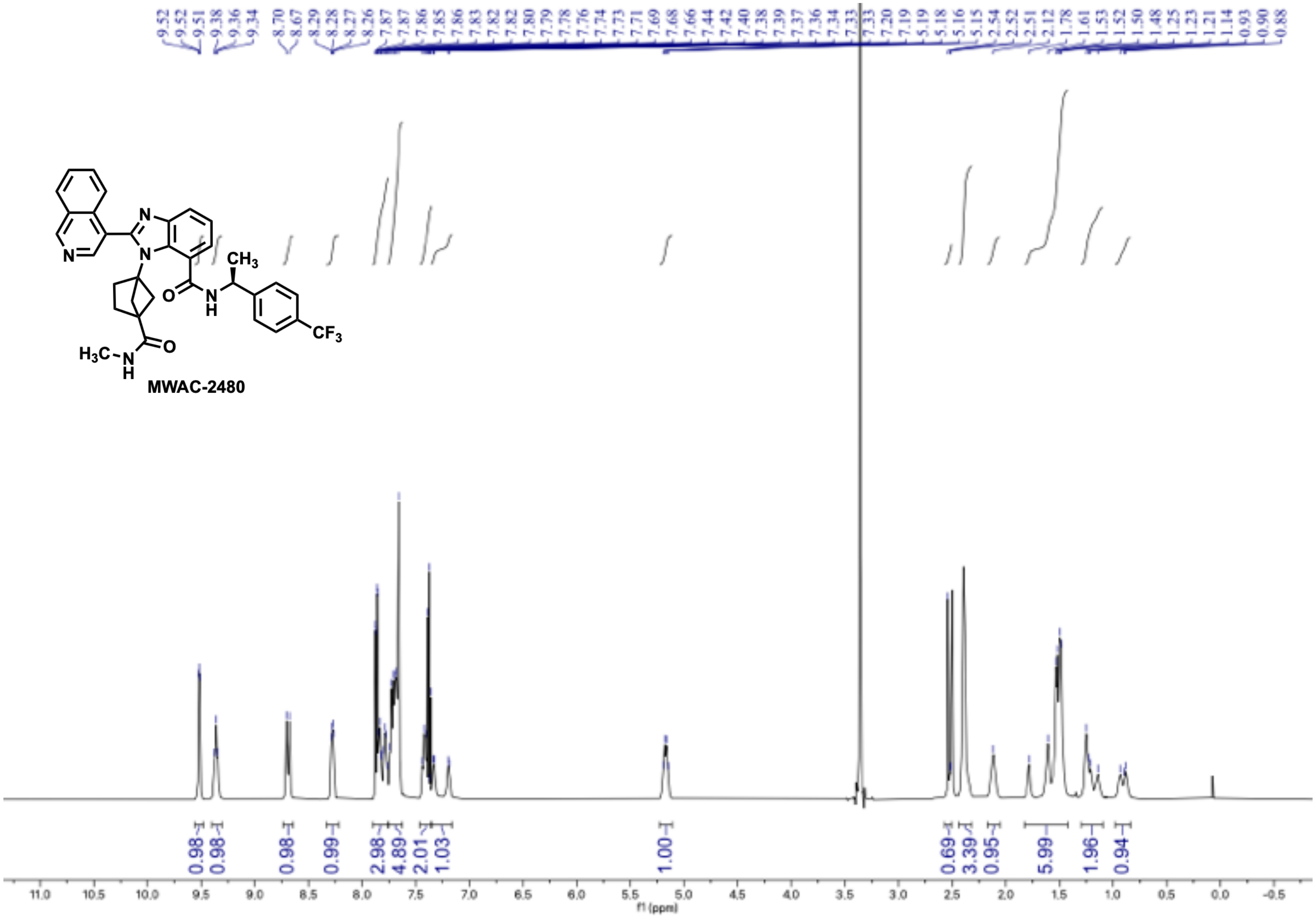

9.52 9.52 9.51 9.38 9.36 9.34 8.70 8.67 8.29 8.28 8.27 8.26 7.87 7.87 7.86 7.85 7.86 7.83 7.82 7.82 7.80 7.79 7.78 7.76 7.74 7.73 7.71 7.69 7.68 7.66 7.44 7.42 7.40 7.38 7.39 7.37 7.36 7.34 7.33 7.33 7.20 7.19 5.19 5.18 5.16 5.15 2.54 2.52 2.51 2.12 1.78 1.61 1.53 1.52 1.50 1.48 1.25 1.23 1.21 1.14 0.93 0.90 0.88
N
N
N
$CH_3$
O
N
H
$CF_3$
O
$H_3C$
N
H
MWAC-2480
0.98 0.98 0.98 0.99 2.98 4.89 2.01 1.03 1.00 0.69 3.39 0.95 5.99 1.96 0.94
11.0 10.5 10.0 9.5 9.0 8.5 8.0 7.5 7.0 6.5 6.0 5.5 5.0 4.5 4.0 3.5 3.0 2.5 2.0 1.5 1.0 0.5 0.0 -0.5
f1 (ppm)

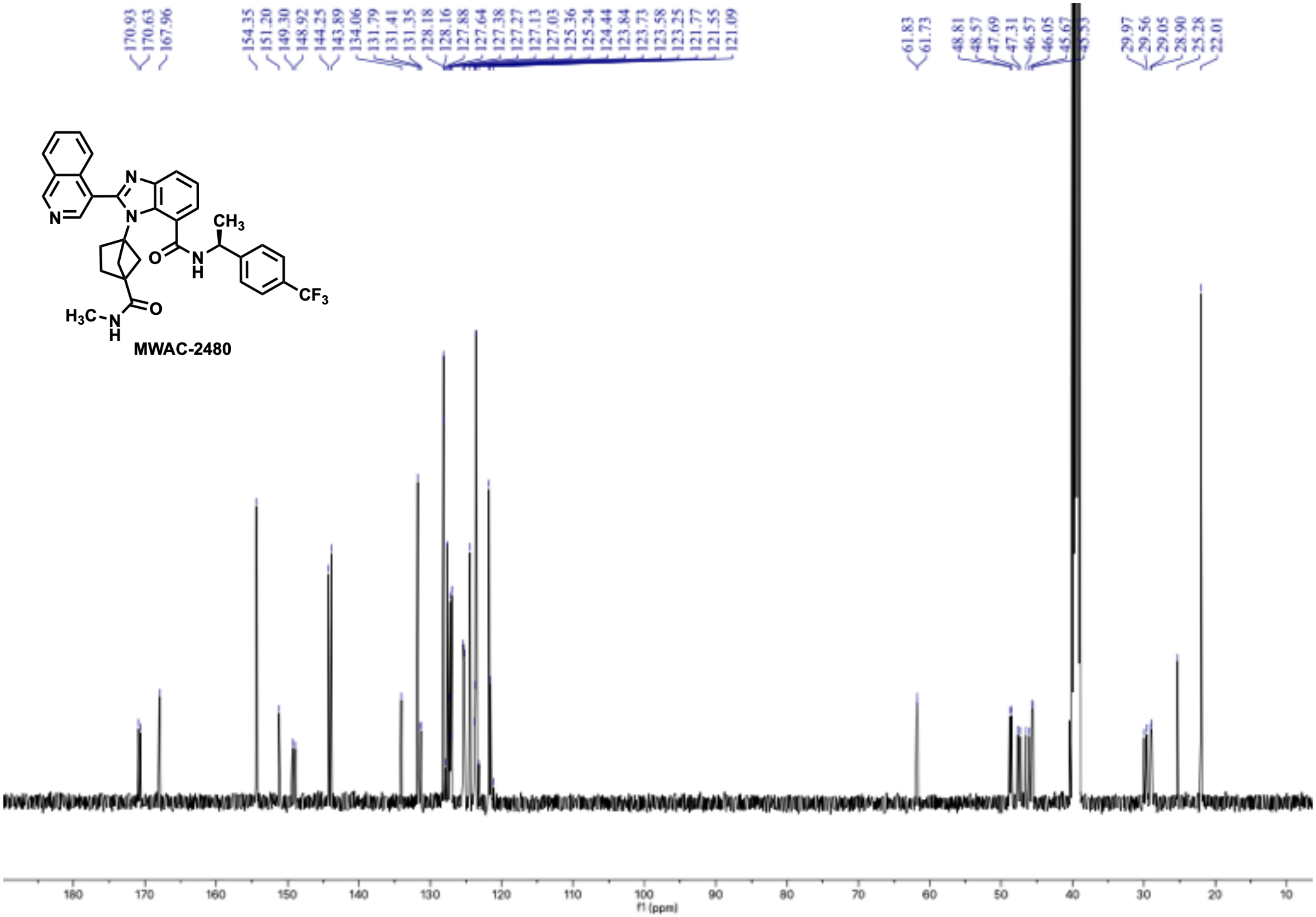

170.93
170.63
167.96
154.35
151.20
149.30
148.92
144.25
143.89
134.06
131.79
131.41
131.35
128.18
128.16
127.88
127.64
127.38
127.27
127.13
127.03
125.36
125.24
124.44
123.84
123.73
123.58
123.25
121.77
121.55
121.09
61.83
61.73
48.81
48.57
47.69
47.31
46.57
46.05
45.67
45.53
29.97
29.56
29.05
28.90
25.28
22.01
N
N
N
$CH_3$
O
N
H
$CF_3$
O
$H_3C$
N
H
MWAC-2480
180 170 160 150 140 130 120 110 100 90 80 70 60 50 40 30 20 10
f1 (ppm)

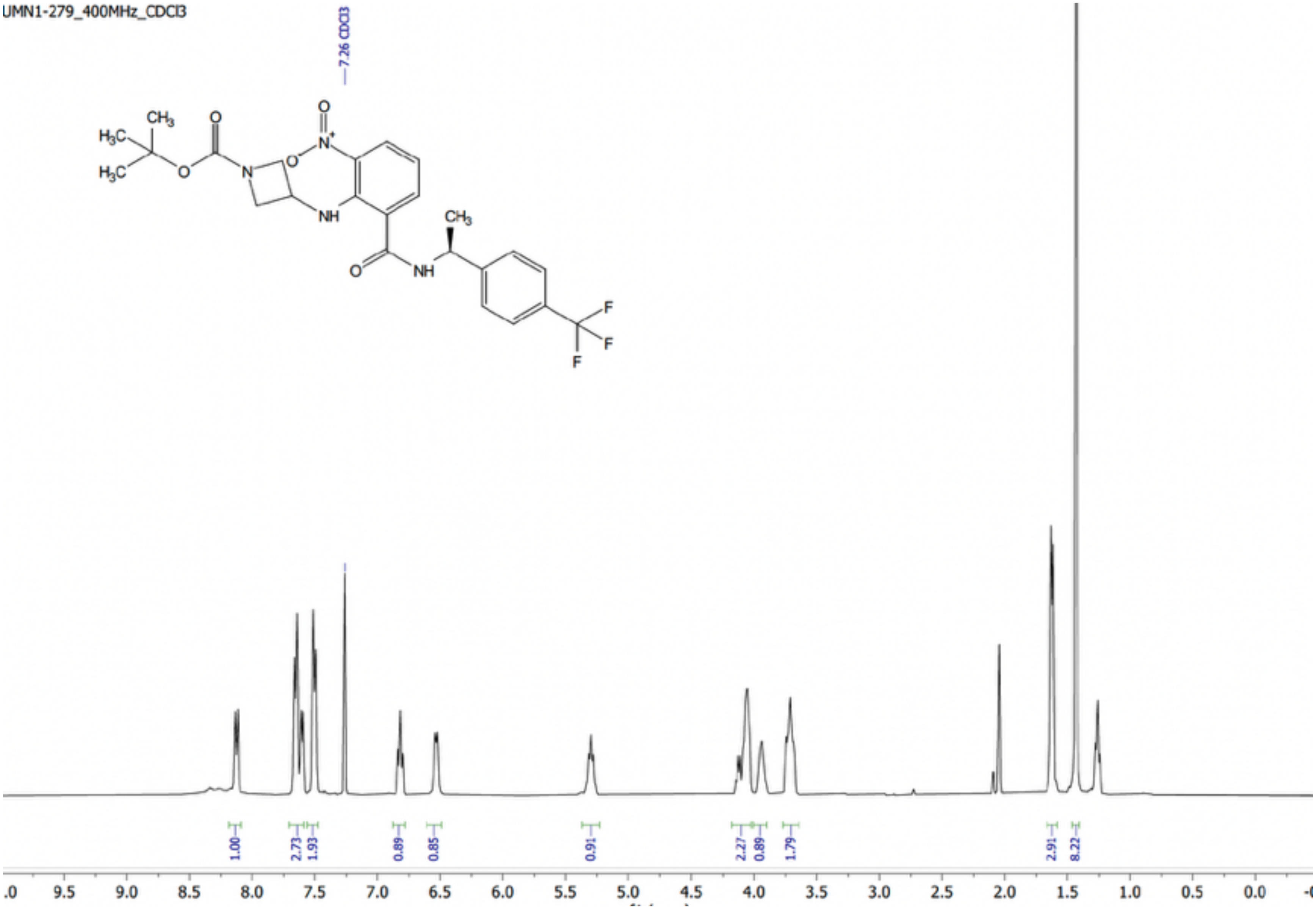

UMN1-279_400MHz_CDCl3
7.26 CDCl3
$H_3C$
$CH_3$
$H_3C$
O
O
N
O
$N^+$
$O^-$
NH
O
NH
$CH_3$
F
F
F
1.00
2.73
1.93
0.89
0.85
0.91
2.27
0.89
1.79
2.91
8.22
.0 9.5 9.0 8.5 8.0 7.5 7.0 6.5 6.0 5.5 5.0 4.5 4.0 3.5 3.0 2.5 2.0 1.5 1.0 0.5 0.0

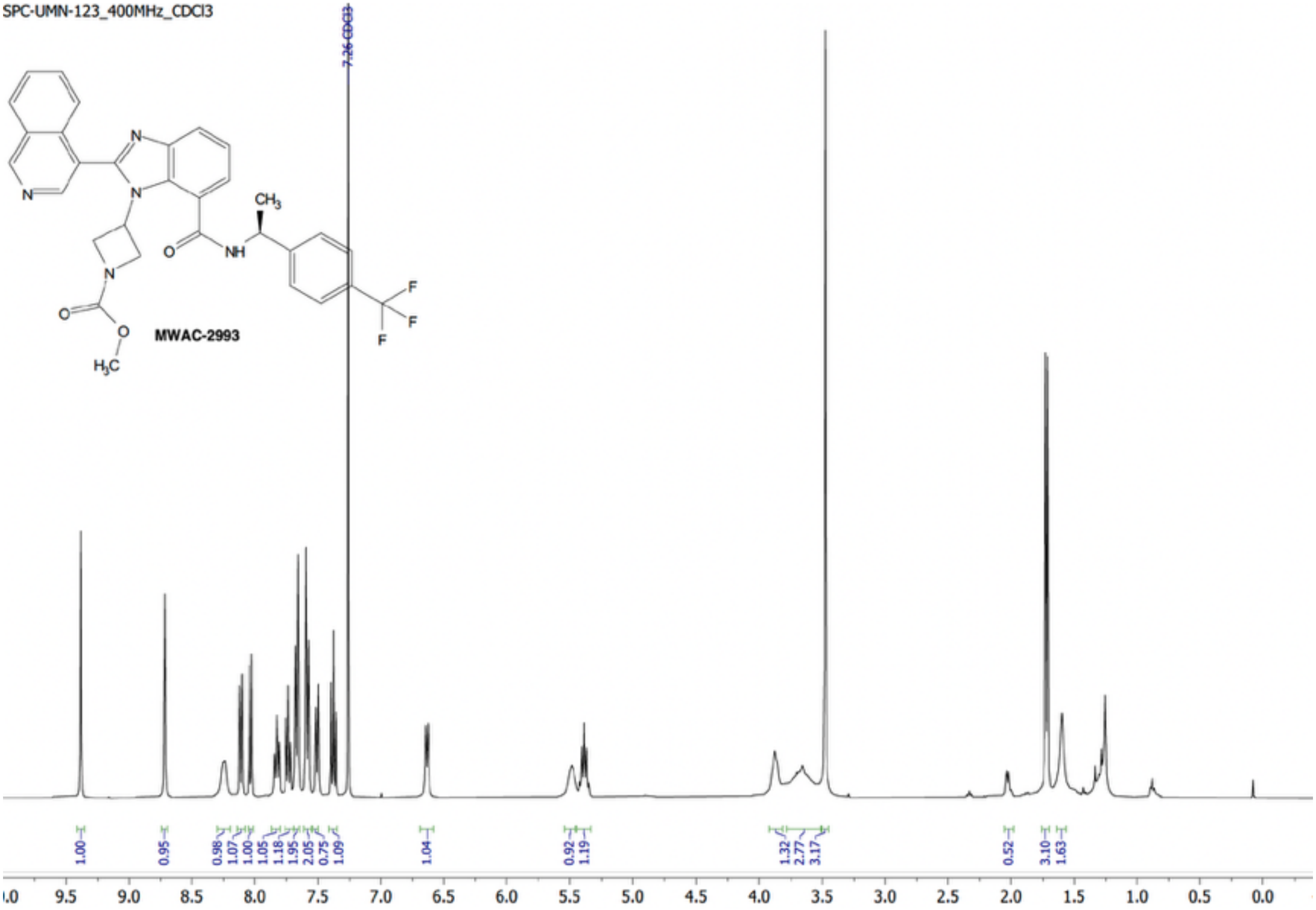

SPC-UMN-123_400MHz_CDCl3
7.26 CDCl3
N
N
N
N
O
O
O
NH
$CH_3$
$H_3C$
F
F
F
MWAC-2993
1.00
0.95
0.98
1.07
1.00
1.05
1.18
1.95
2.05
0.75
1.09
1.04
0.92
1.19
1.32
2.77
3.17
0.52
3.10
1.63
9.5 9.0 8.5 8.0 7.5 7.0 6.5 6.0 5.5 5.0 4.5 4.0 3.5 3.0 2.5 2.0 1.5 1.0 0.5 0.0

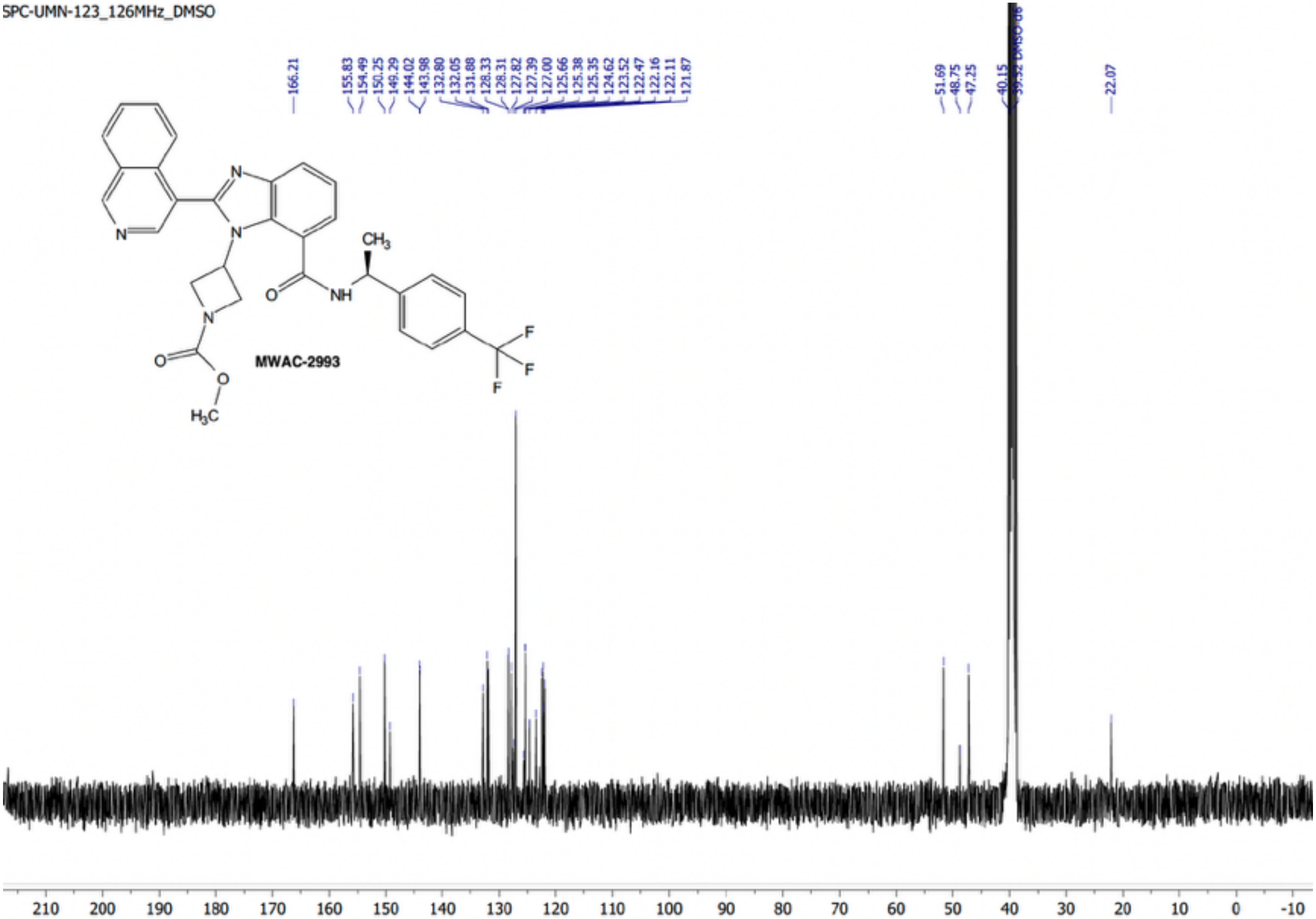

SPC-UMN-123_126MHz_DMSO
166.21
155.83
154.49
150.25
149.29
144.02
143.98
132.80
132.05
131.88
128.33
128.31
127.82
127.39
127.00
125.66
125.38
125.35
124.62
123.52
122.47
122.16
122.11
121.87
51.69
48.75
47.25
40.15
39.52 DMSO-d6
22.07
N
N
N
$CH_3$
O
NH
N
O
O
$H_3C$
F
F
F
MWAC-2993
210 200 190 180 170 160 150 140 130 120 110 100 90 80 70 60 50 40 30 20 10 0 -10

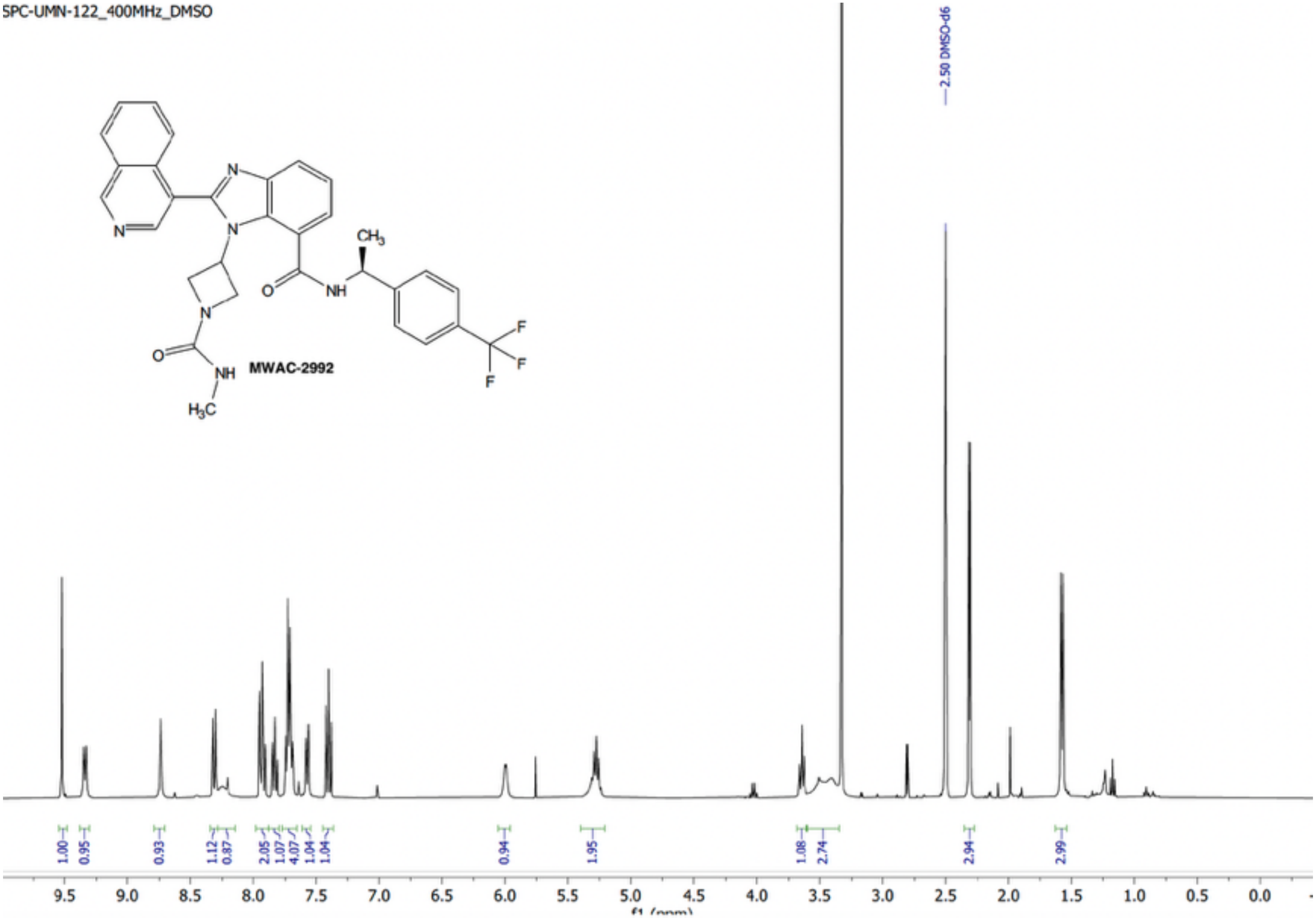

SPC-UMN-122_400MHz_DMSO
2.50 DMSO-d6
N
N
N
$CH_3$
O
NH
N
F
F
F
O
NH
$H_3C$
MWAC-2992
1.00
0.95
0.93
1.12
0.87
2.05
1.07
4.07
1.04
1.04
0.94
1.95
1.08
2.74
2.94
2.99
9.5 9.0 8.5 8.0 7.5 7.0 6.5 6.0 5.5 5.0 4.5 4.0 3.5 3.0 2.5 2.0 1.5 1.0 0.5 0.0
f1 (ppm)

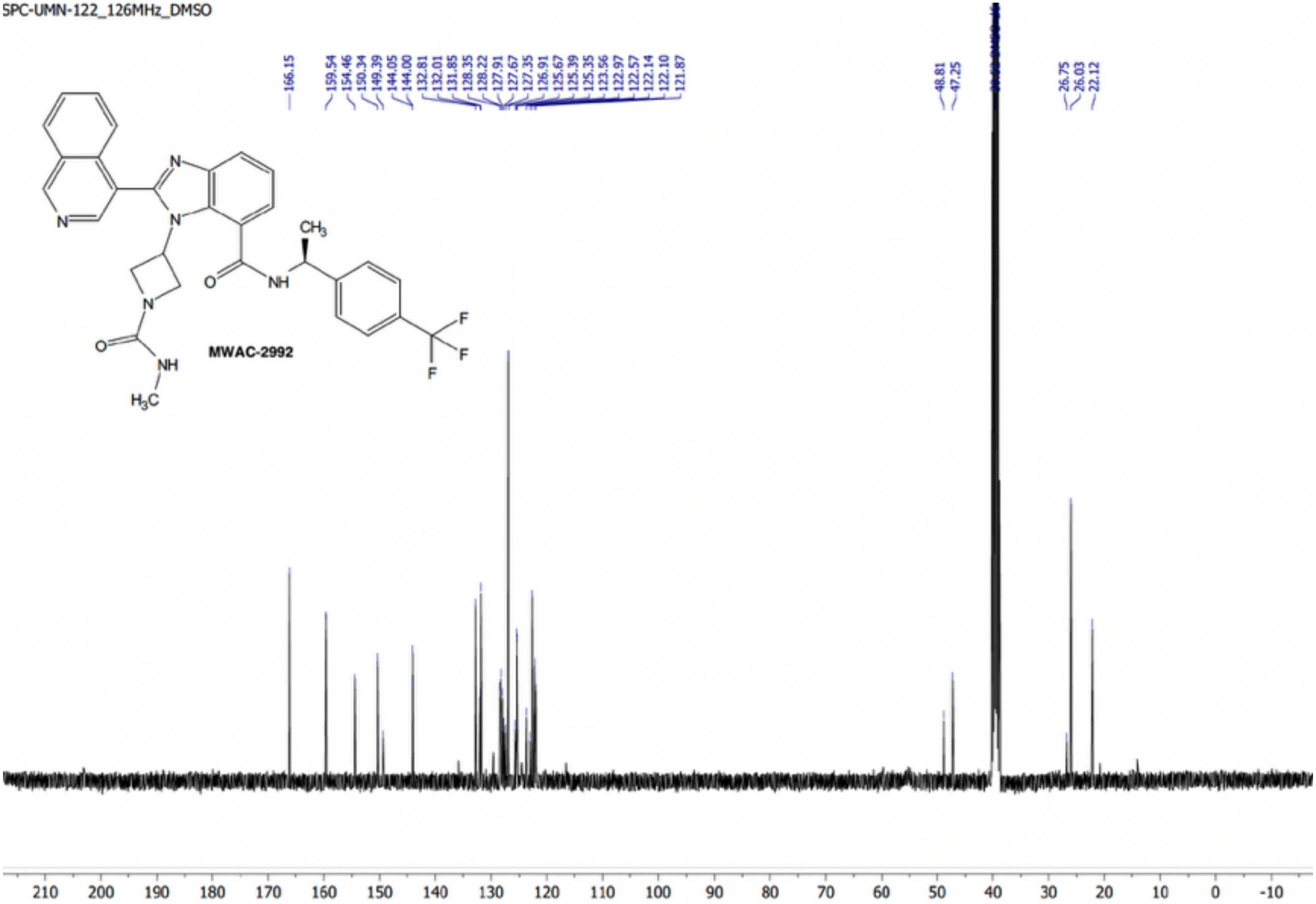

SPC-UMN-122_126MHz_DMSO
166.15
159.54
154.46
150.34
149.39
144.05
144.00
132.81
132.01
131.85
128.35
128.22
127.91
127.67
127.35
126.91
125.67
125.39
125.35
123.56
122.97
122.57
122.14
122.10
121.87
48.81
47.25
26.75
26.03
22.12
N
N
N
$CH_3$
O
NH
N
O
NH
$H_3C$
F
F
F
MWAC-2992
210 200 190 180 170 160 150 140 130 120 110 100 90 80 70 60 50 40 30 20 10 0 -10

UMN2-172_400MHz-CDCl3

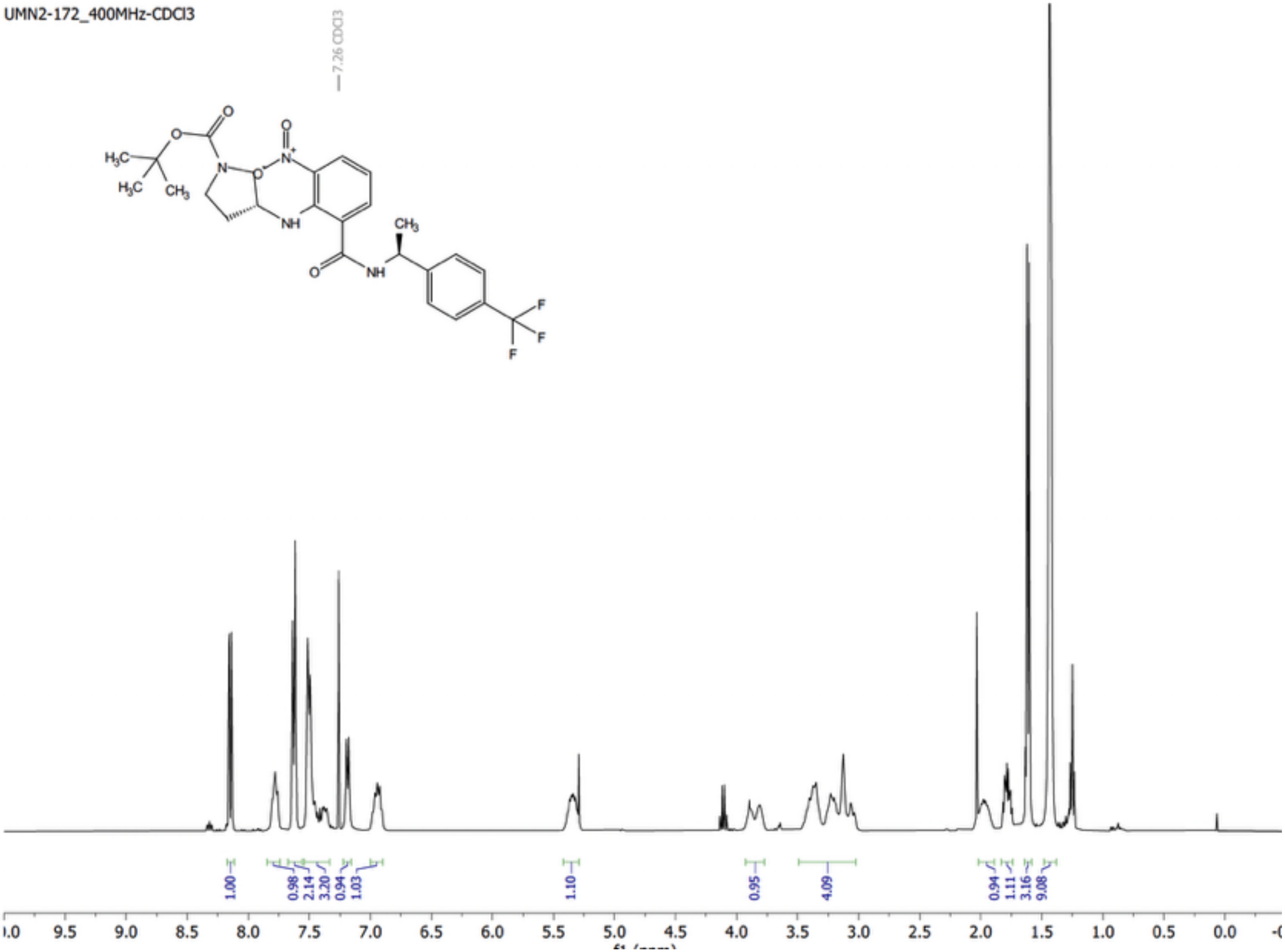

SPC-UMN-125_DMSO-400MHz

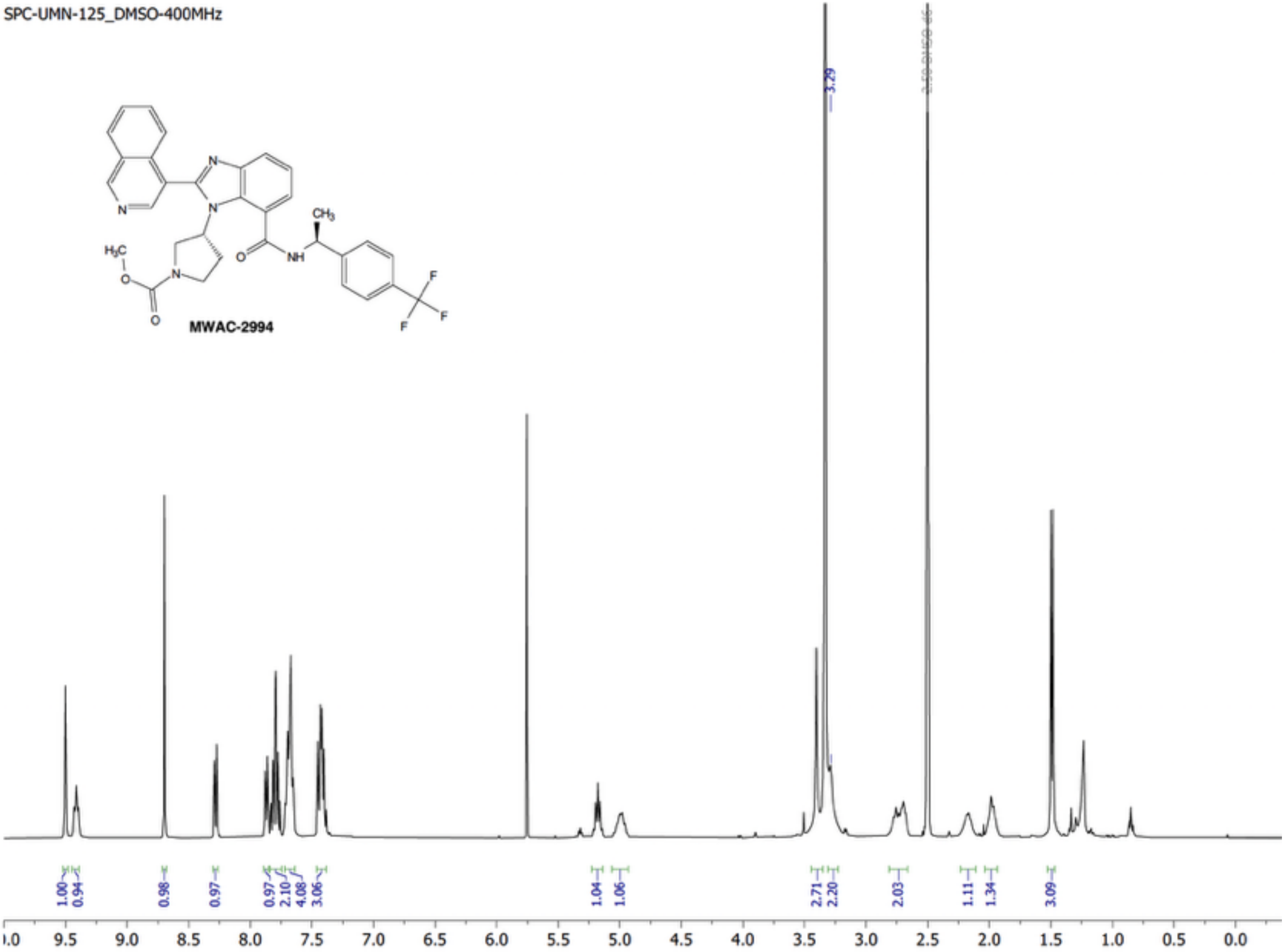

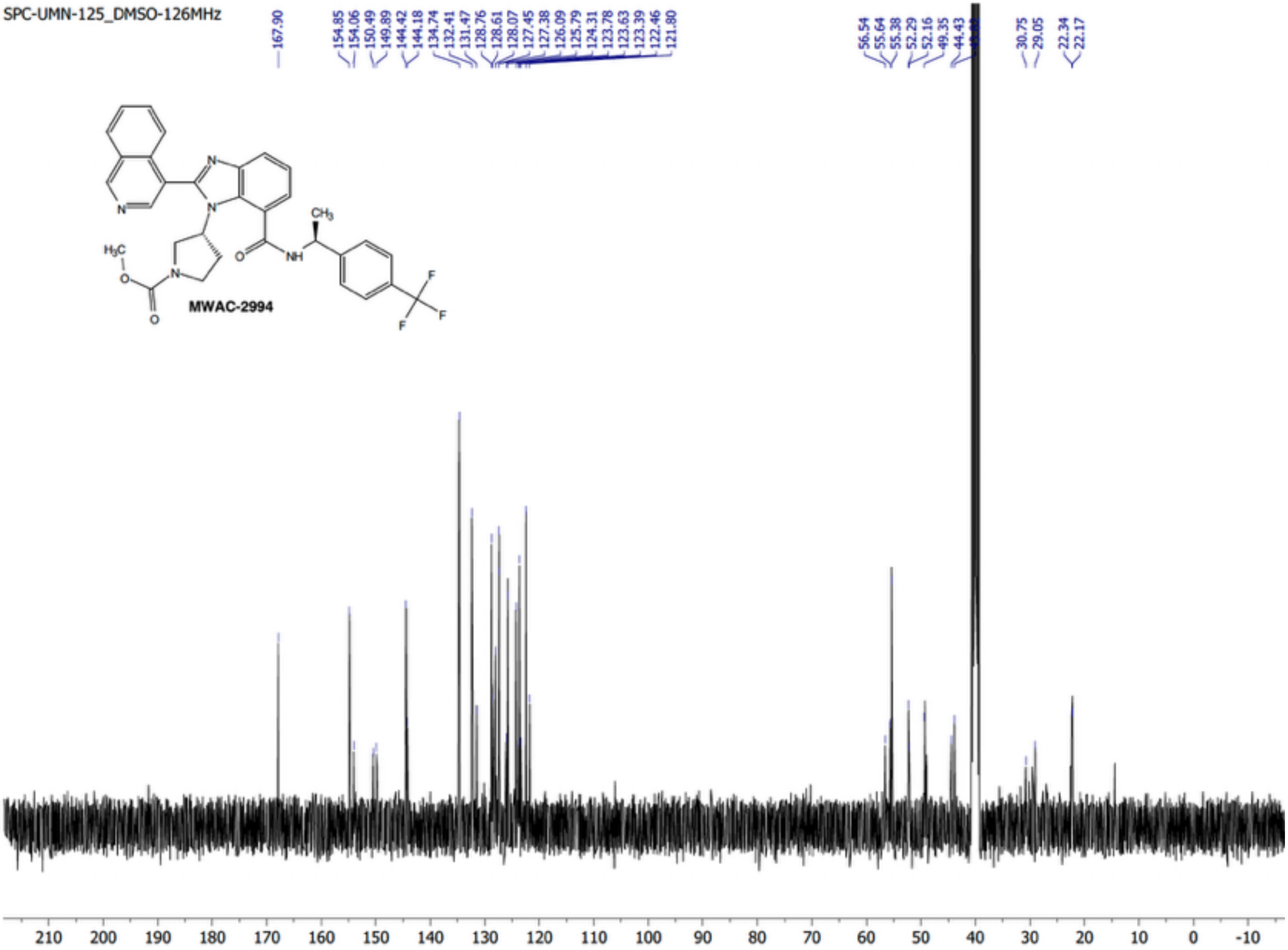
SPC-UMN-125_DMSO-126MHz
167.90
154.85
154.06
150.49
149.89
144.42
144.18
134.74
132.41
131.47
128.76
128.61
128.07
127.45
127.38
126.09
125.79
124.31
123.78
123.63
123.39
122.46
121.80
56.54
55.64
55.38
52.29
52.16
49.35
44.43
43.82
30.75
29.05
22.34
22.17
N
N
N
$CH_3$
O
NH
$H_3C$
O
N
O
F
F
F
MWAC-2994
210 200 190 180 170 160 150 140 130 120 110 100 90 80 70 60 50 40 30 20 10 0 -10

SPC-UMN-124_DMSO-400MHz

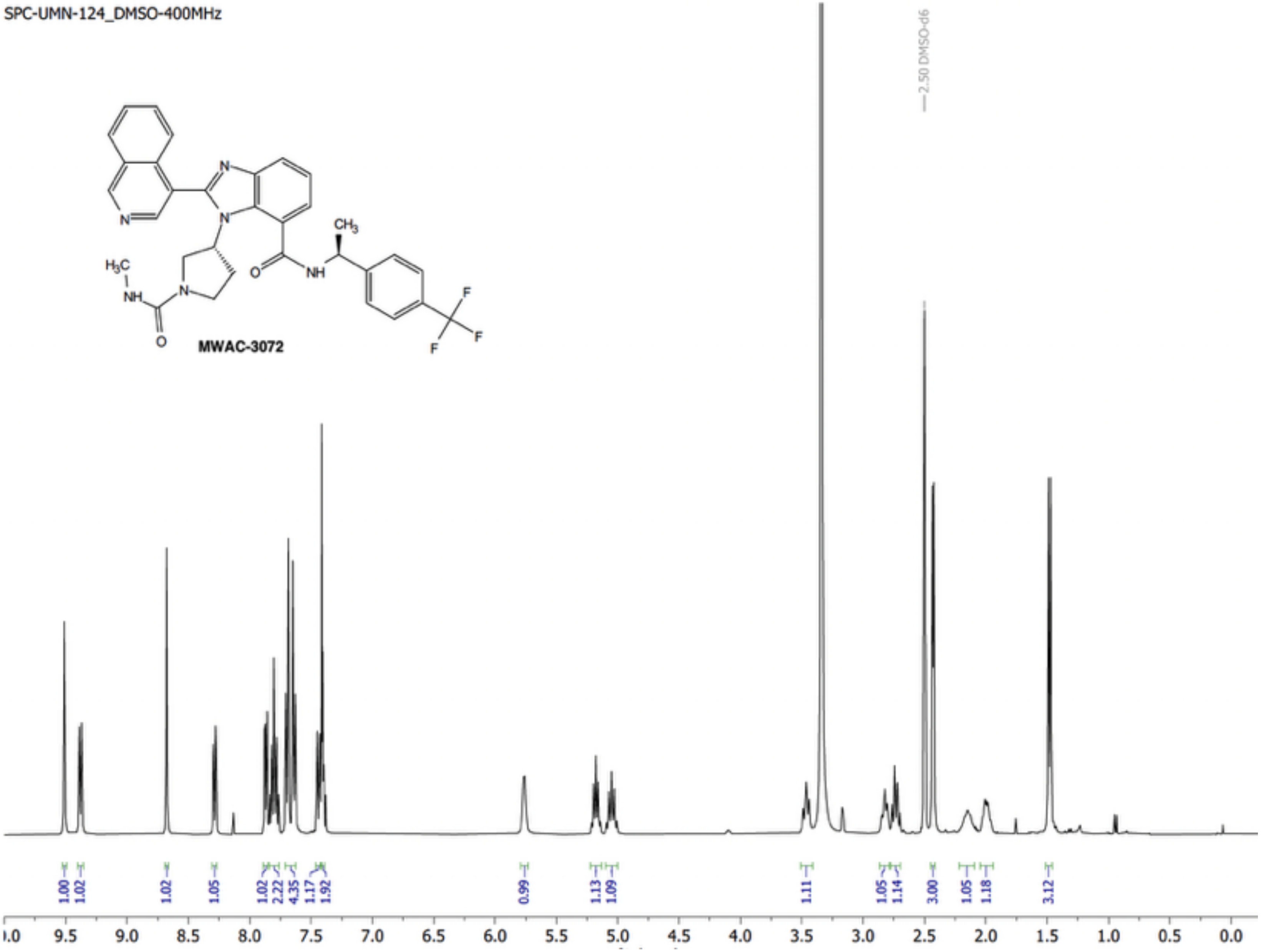

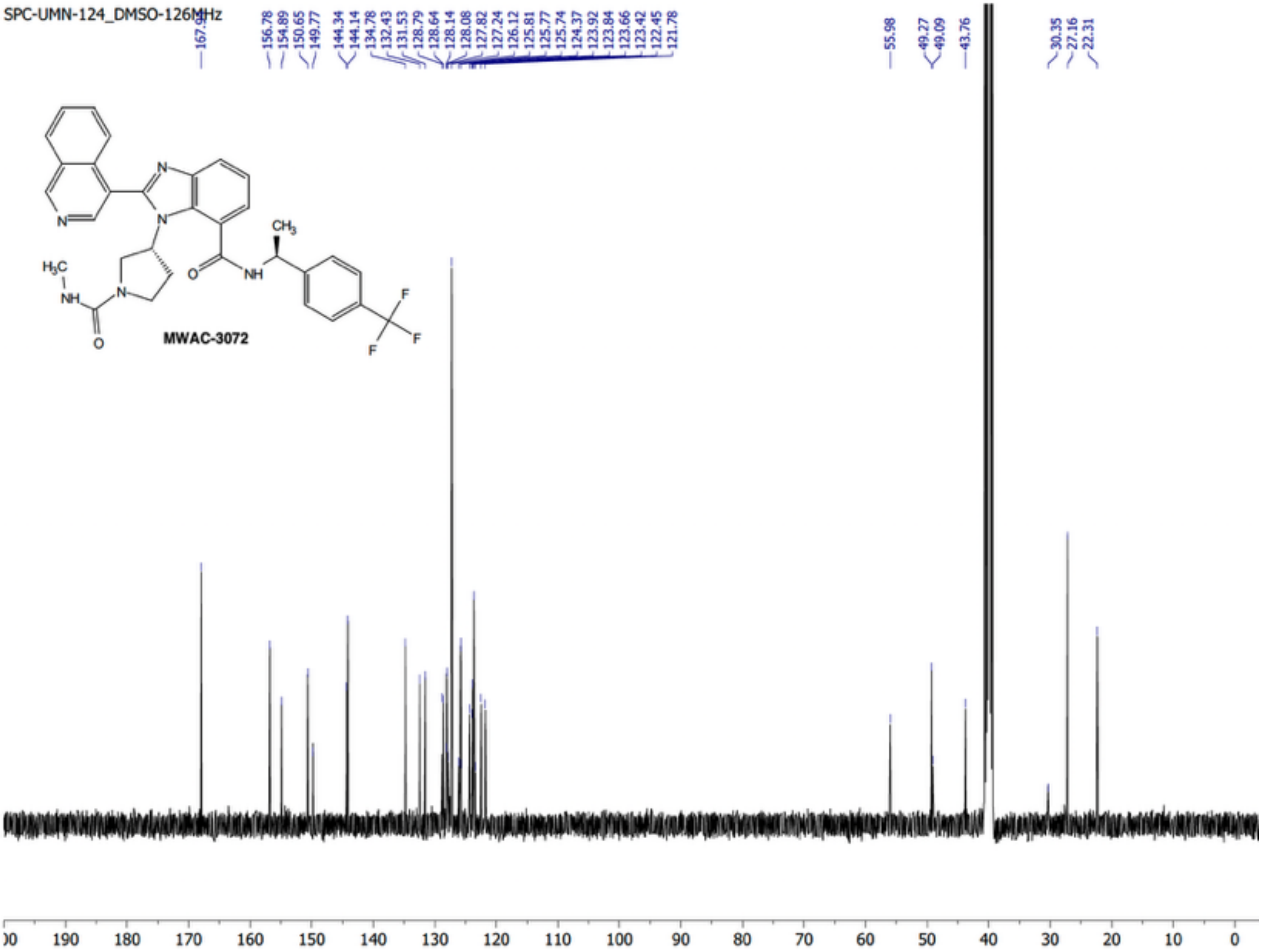

SPC-UMN-124_DMSO-126MHz
167.94
156.78
154.89
150.65
149.77
144.34
144.14
134.78
132.43
131.53
128.79
128.64
128.14
128.08
127.82
127.24
126.12
125.81
125.77
125.74
124.37
123.92
123.84
123.66
123.42
122.45
121.78
55.98
49.27
49.09
43.76
30.35
27.16
22.31
N
N
N
$CH_3$
O
NH
$H_3C$
NH
N
O
F
F
F
MWAC-3072
190
180
170
160
150
140
130
120
110
100
90
80
70
60
50
40
30
20
10
0

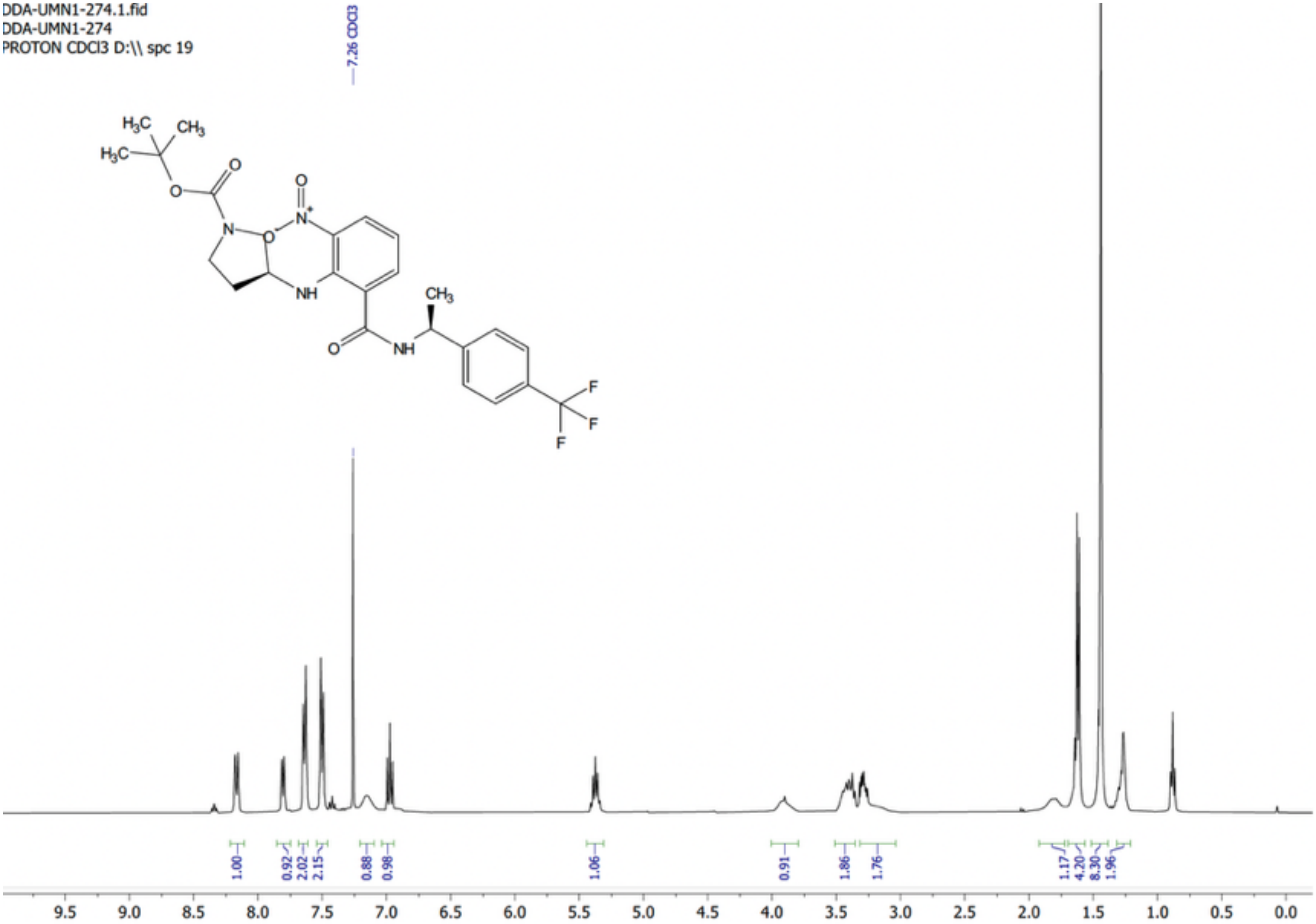

DDA-UMN1-274.1.fid
DDA-UMN1-274
PROTON CDCl3 D:\\ spc 19
7.26 CDCl3
$H_3C$
$CH_3$
$H_3C$
O
O
N
O
$N^+$
$O^-$
NH
$CH_3$
O
NH
F
F
F
1.00
0.92
2.02
2.15
0.88
0.98
1.06
0.91
1.86
1.76
1.17
4.20
8.30
1.96
9.5 9.0 8.5 8.0 7.5 7.0 6.5 6.0 5.5 5.0 4.5 4.0 3.5 3.0 2.5 2.0 1.5 1.0 0.5 0.0

SPC-UMN-127_400MHz_DMSO

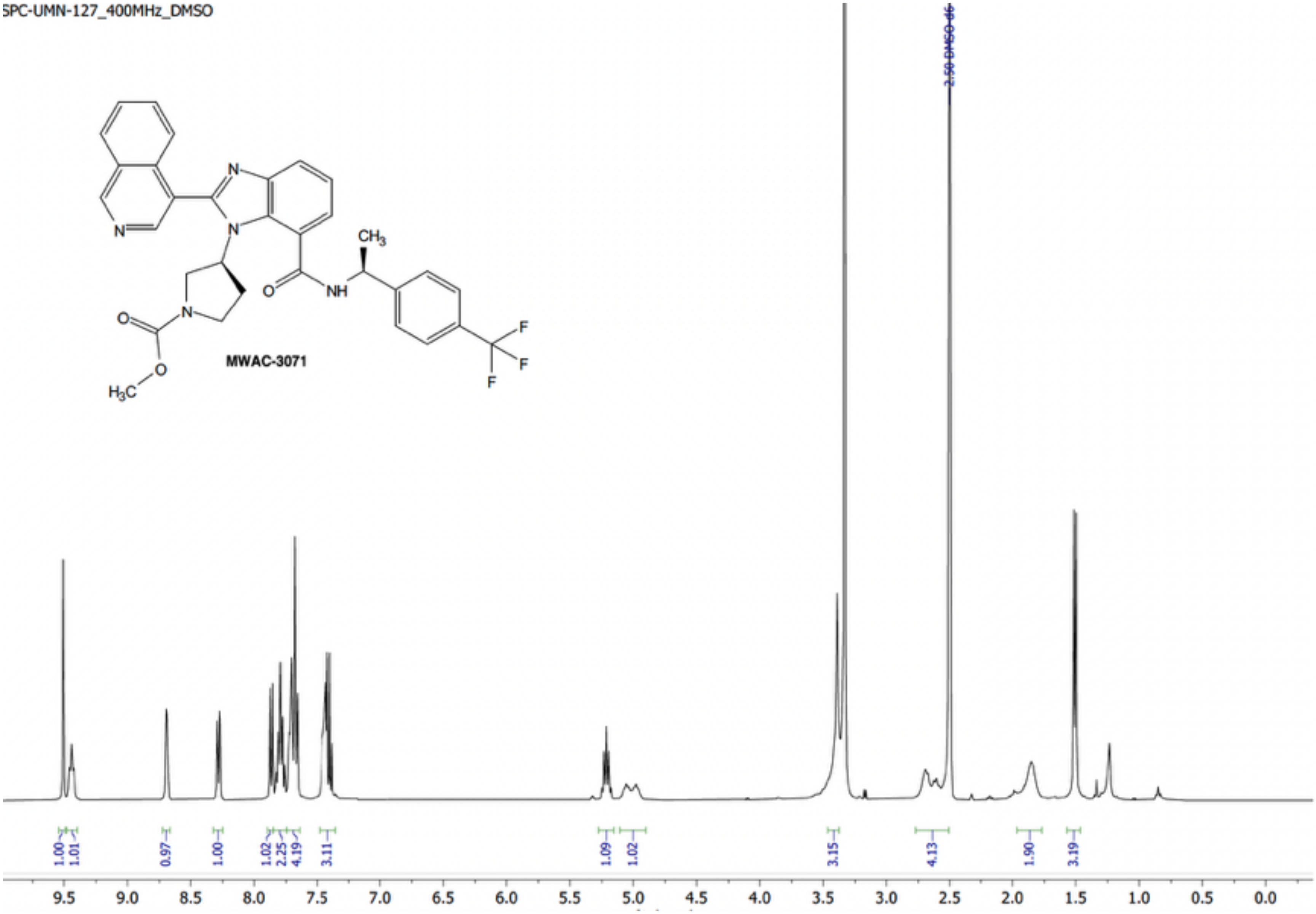

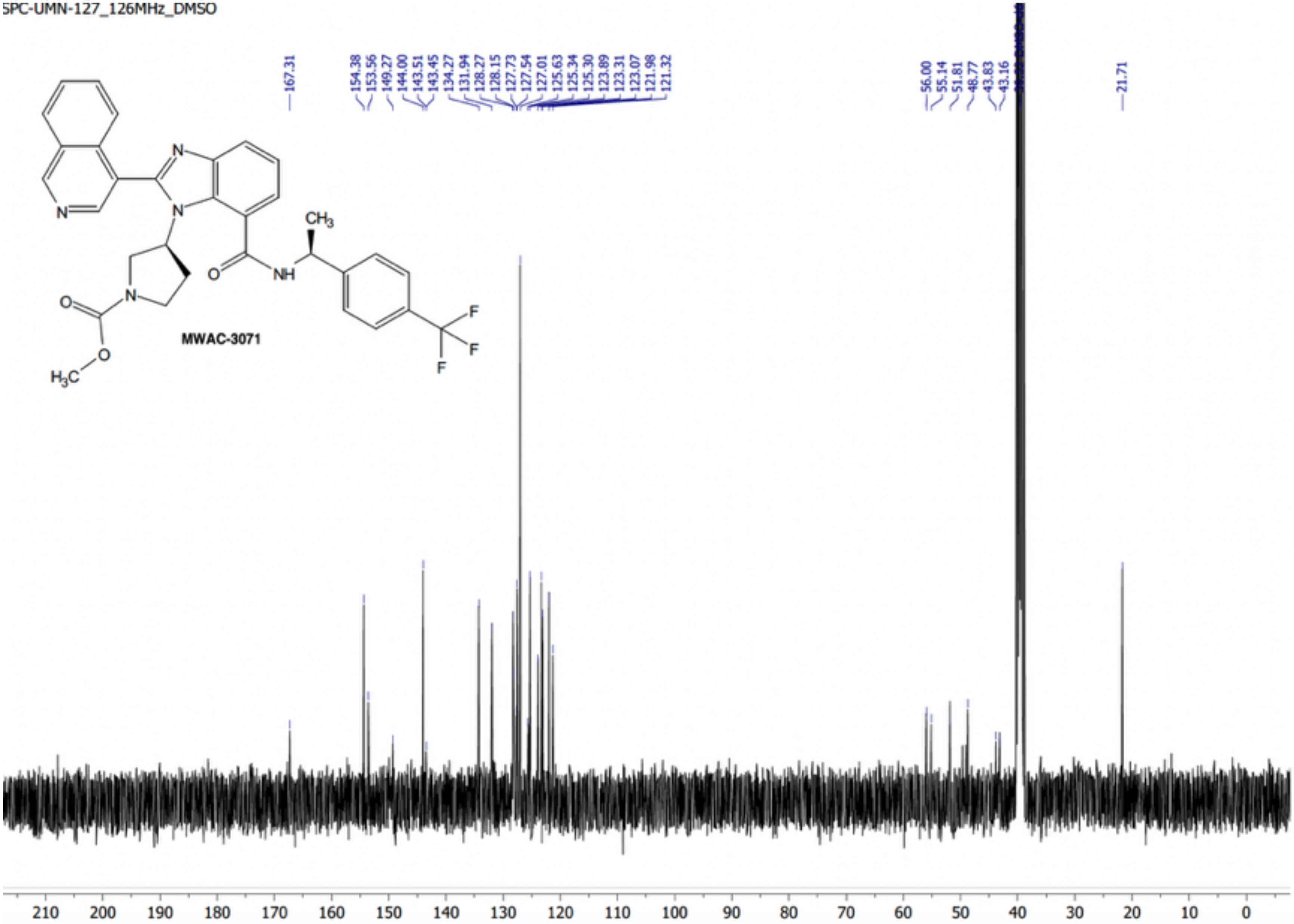

SPC-UMN-127_126MHz_DMSO
167.31
154.38
153.56
149.27
144.00
143.51
143.45
134.27
131.94
128.27
128.15
127.73
127.54
127.01
125.63
125.34
125.30
123.89
123.31
123.07
121.98
121.32
56.00
55.14
51.81
48.77
43.83
43.16
39.52 DMSO-d6
21.71
N
N
N
$CH_3$
O
NH
N
O
O
$H_3C$
F
F
F
MWAC-3071
210 200 190 180 170 160 150 140 130 120 110 100 90 80 70 60 50 40 30 20 10 0

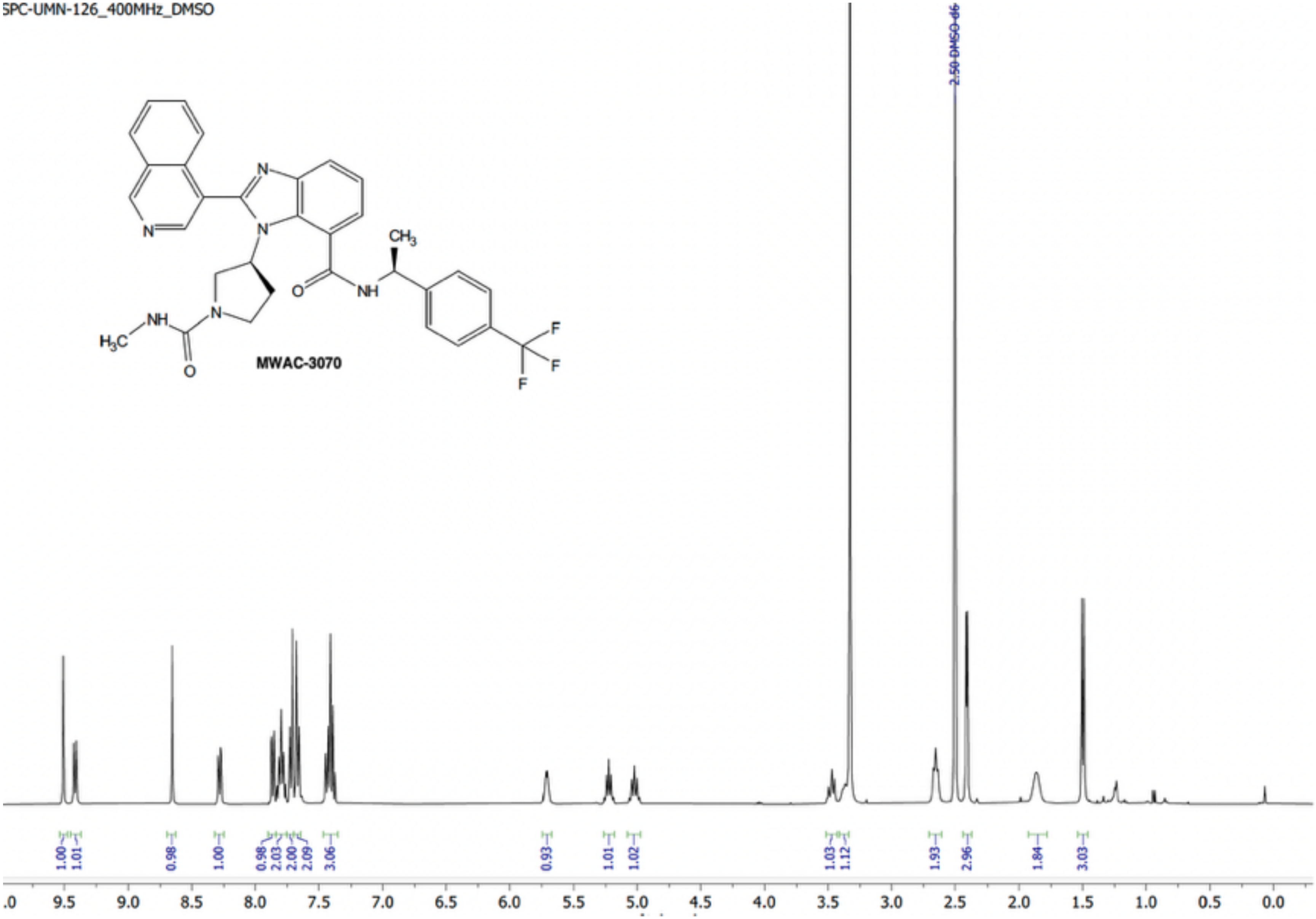

SPC-UMN-126_400MHz_DMSO
2.50 DMSO-d6
N
N
N
N
O
NH
$CH_3$
NH
$H_3C$
O
F
F
F
MWAC-3070
1.00
1.01
0.98
1.00
0.98
2.03
2.00
2.09
3.06
0.93
1.01
1.02
1.03
1.12
1.93
2.96
1.84
3.03
.0 9.5 9.0 8.5 8.0 7.5 7.0 6.5 6.0 5.5 5.0 4.5 4.0 3.5 3.0 2.5 2.0 1.5 1.0 0.5 0.0

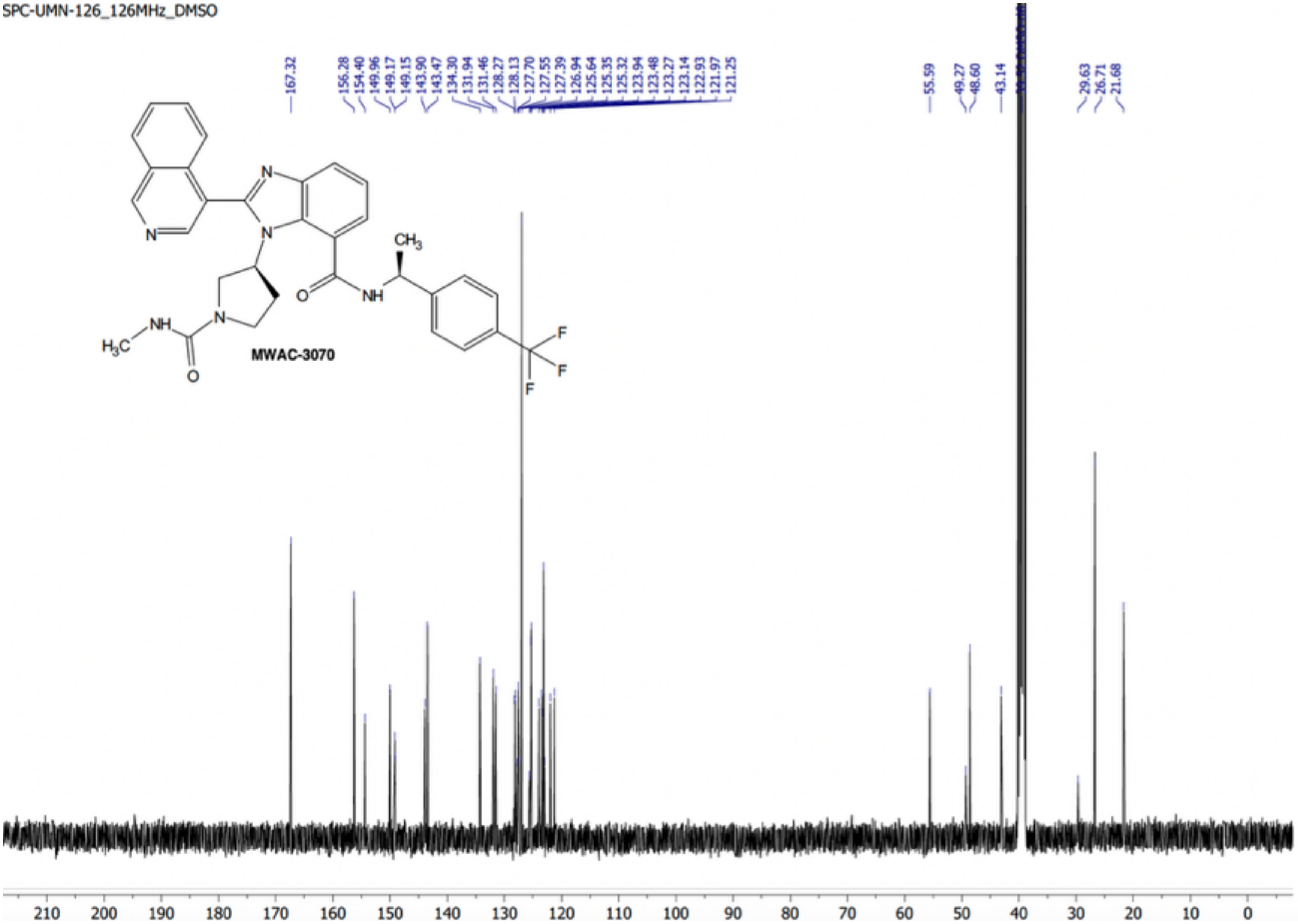

SPC-UMN-126_126MHz_DMSO
167.32
156.28
154.40
149.96
149.17
149.15
143.90
143.47
134.30
131.94
131.46
128.27
128.13
127.70
127.55
127.39
126.94
125.64
125.35
125.32
123.94
123.48
123.27
123.14
122.93
121.97
121.25
55.59
49.27
48.60
43.14
39.52 DMSO-d6
29.63
26.71
21.68
N
N
N
$CH_3$
O
NH
N
NH
$H_3C$
O
F
F
F
MWAC-3070
210 200 190 180 170 160 150 140 130 120 110 100 90 80 70 60 50 40 30 20 10 0

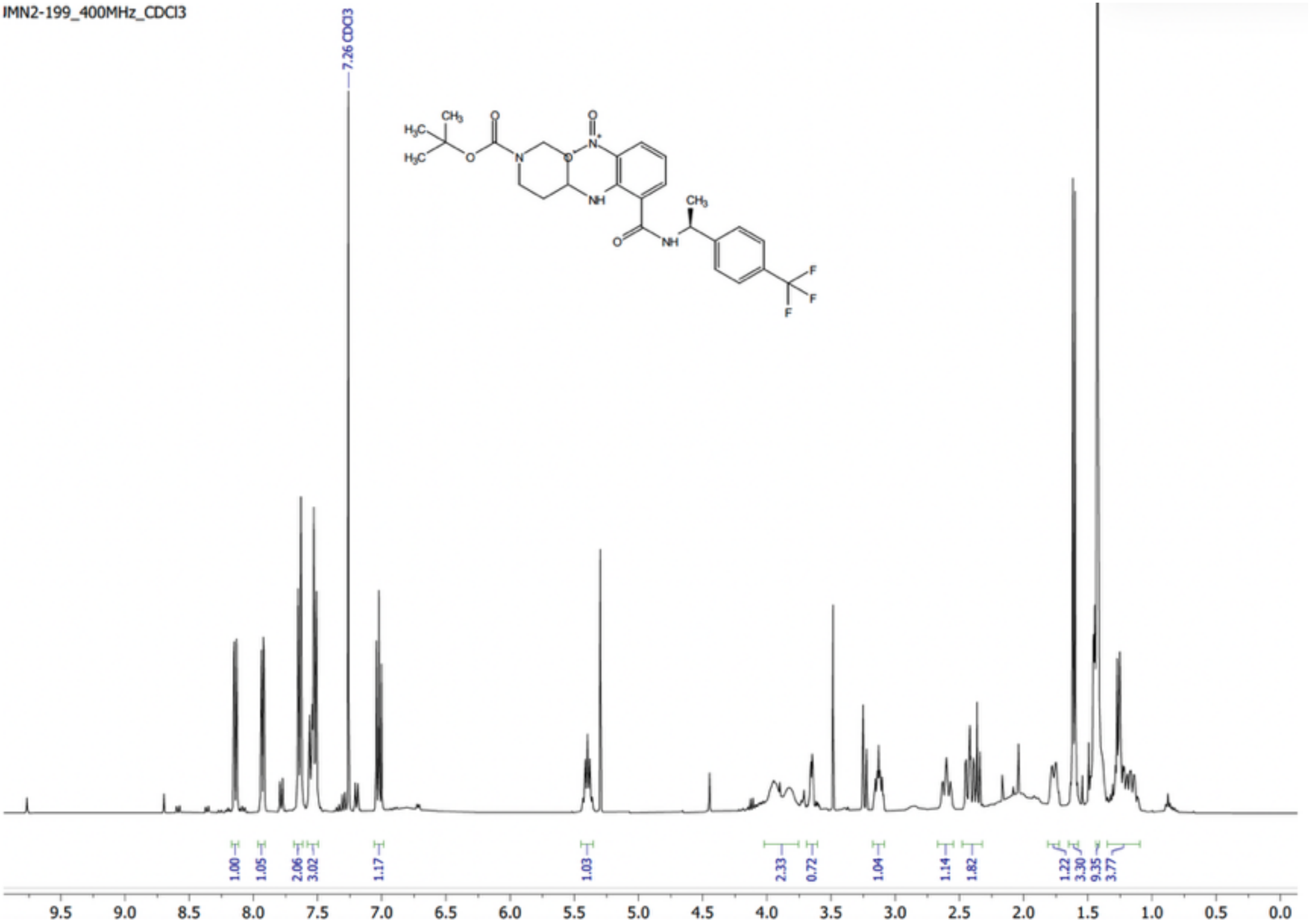

JMN2-199_400MHz_CDCl3
7.26 CDCl3
$CH_3$
$H_3C$
$H_3C$
O
O
N
O
$N^+$
$O^-$
NH
O
NH
$CH_3$
F
F
F
1.00
1.05
2.06
3.02
1.17
1.03
2.33
0.72
1.04
1.14
1.82
1.22
3.30
9.35
3.77
9.5 9.0 8.5 8.0 7.5 7.0 6.5 6.0 5.5 5.0 4.5 4.0 3.5 3.0 2.5 2.0 1.5 1.0 0.5 0.0

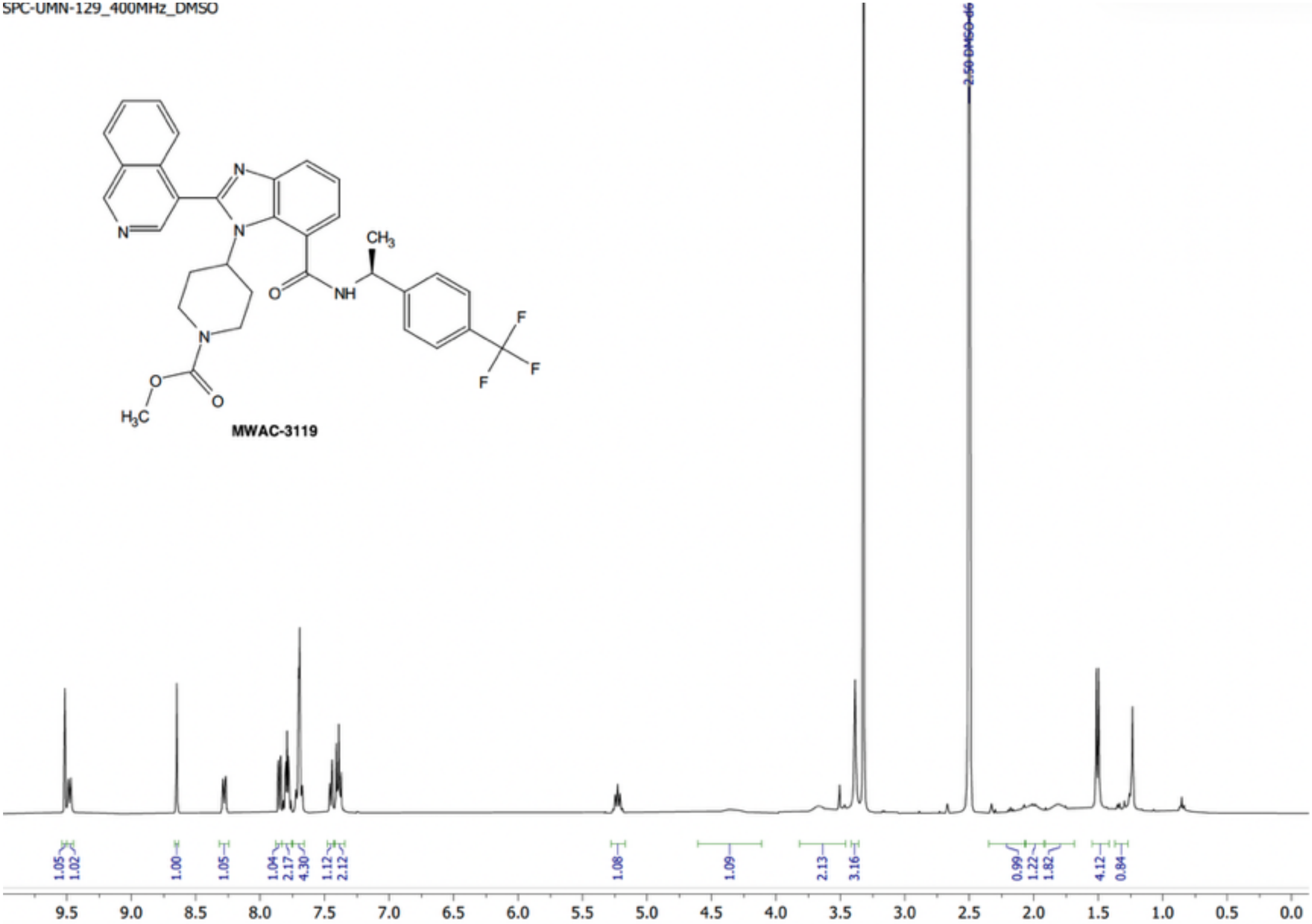

SPC-UMN-129_400MHz_DMSO
N
N
N
O
NH
$CH_3$
F
F
F
N
O
O
$H_3C$
MWAC-3119
2.50 DMSO-d6
1.05
1.02
1.00
1.05
1.04
2.17
4.30
1.12
2.12
1.08
1.09
2.13
3.16
0.99
1.22
1.82
4.12
0.84
9.5 9.0 8.5 8.0 7.5 7.0 6.5 6.0 5.5 5.0 4.5 4.0 3.5 3.0 2.5 2.0 1.5 1.0 0.5 0.0

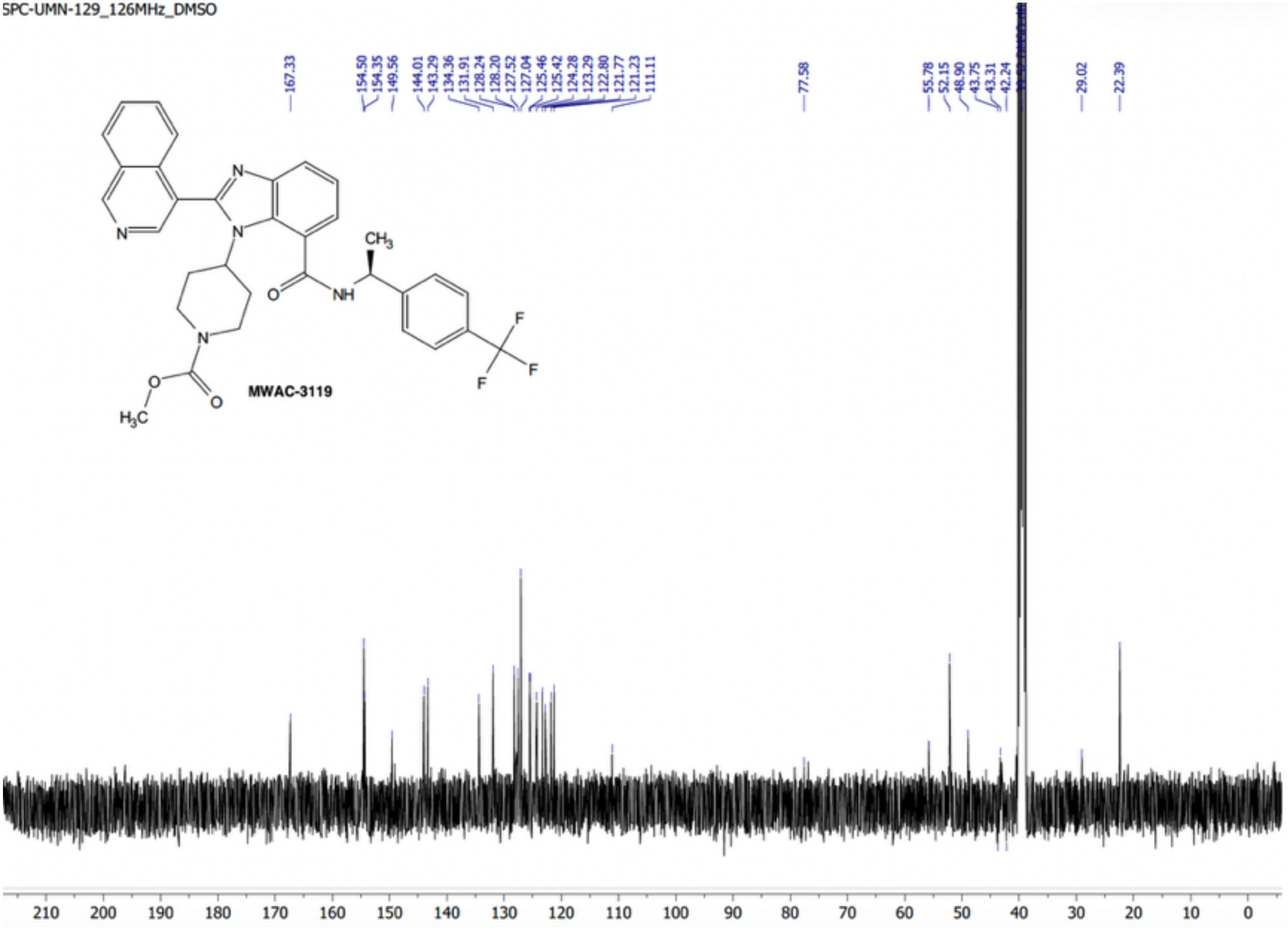

SPC-UMN-129_126MHz_DMSO
167.33
154.50
154.35
149.56
144.01
143.29
134.36
131.91
128.24
128.20
127.52
127.04
125.46
125.42
124.28
123.29
122.80
121.77
121.23
111.11
77.58
55.78
52.15
48.90
43.75
43.31
42.24
39.52 DMSO-d6
29.02
22.39
N
N
N
O
NH
$CH_3$
F
F
F
N
O
O
$H_3C$
MWAC-3119
210 200 190 180 170 160 150 140 130 120 110 100 90 80 70 60 50 40 30 20 10 0

SPC-UMN-128_DMSO-400MHz

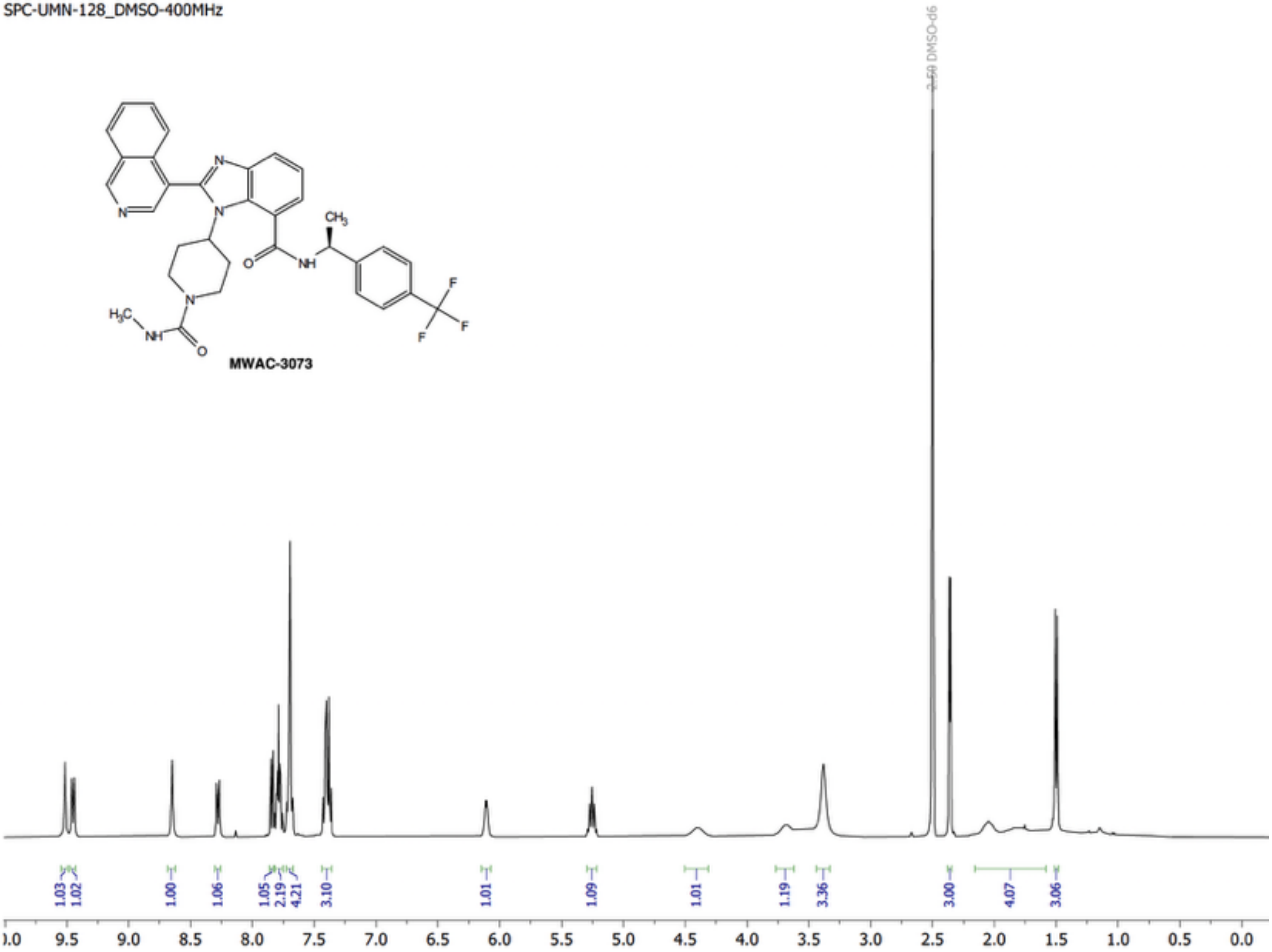


**MWAC-3073**

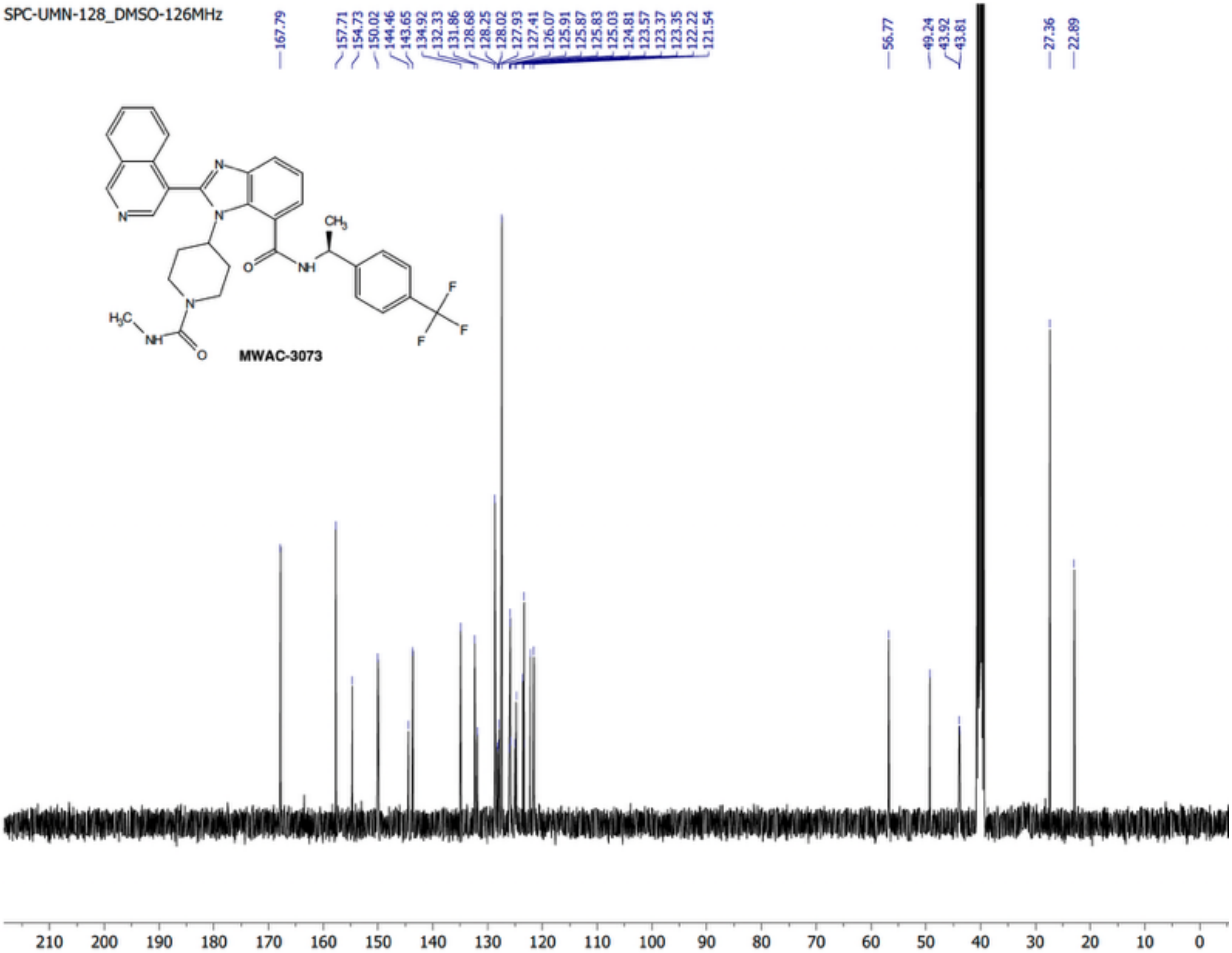

SPC-UMN-128_DMSO-126MHz
167.79
157.71
154.73
150.02
144.46
143.65
134.92
132.33
131.86
128.68
128.25
128.02
127.93
127.41
126.07
125.91
125.87
125.83
125.03
124.81
123.57
123.37
123.35
122.22
121.54
56.77
49.24
43.92
43.81
27.36
22.89
N
N
N
$CH_3$
O
NH
F
F
F
N
$H_3C$
NH
O
MWAC-3073
210 200 190 180 170 160 150 140 130 120 110 100 90 80 70 60 50 40 30 20 10 0

UMN2-201
400MHz-CDCl3

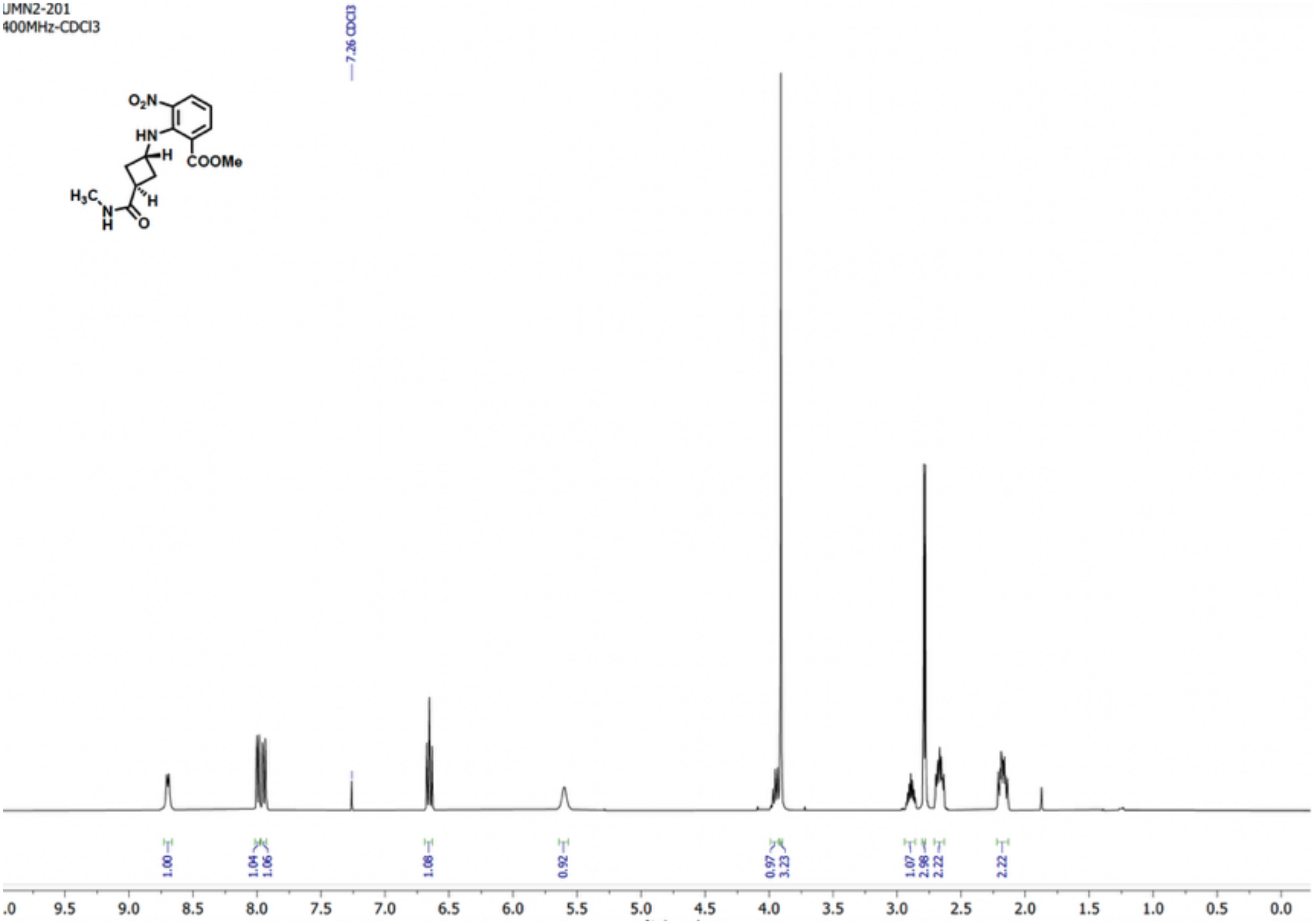

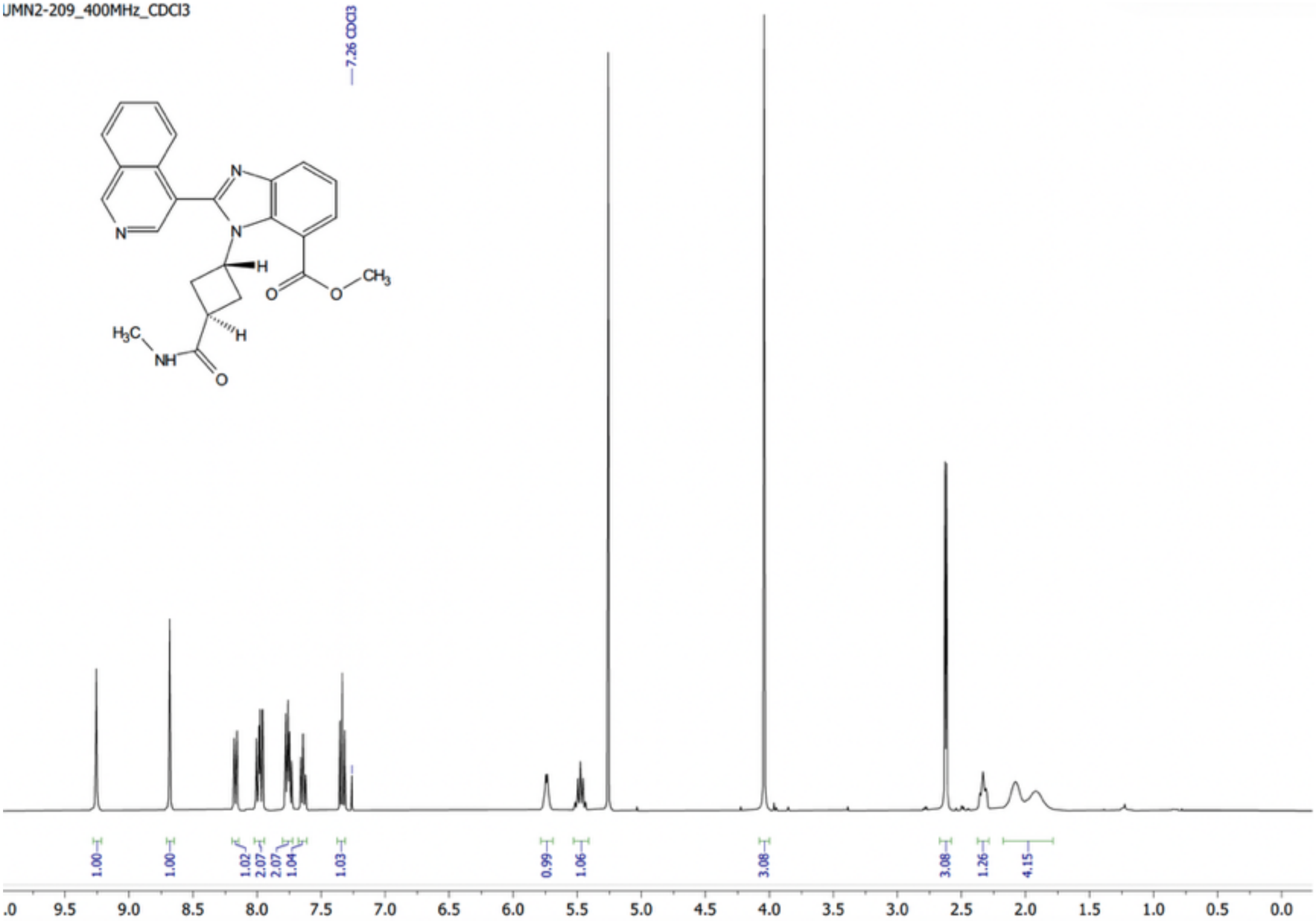

UMN2-209_400MHz_CDCl3
7.26 CDCl3
N
N
N
H
H
O
O
$CH_3$
$H_3C$
NH
O
1.00
1.00
1.02
2.07
2.07
1.04
1.03
0.99
1.06
3.08
3.08
1.26
4.15
.0 9.5 9.0 8.5 8.0 7.5 7.0 6.5 6.0 5.5 5.0 4.5 4.0 3.5 3.0 2.5 2.0 1.5 1.0 0.5 0.0

DDA-UMN1-326.1.fid
DDA-UMN1-326
PROTON DMSO D:\\ umn 19

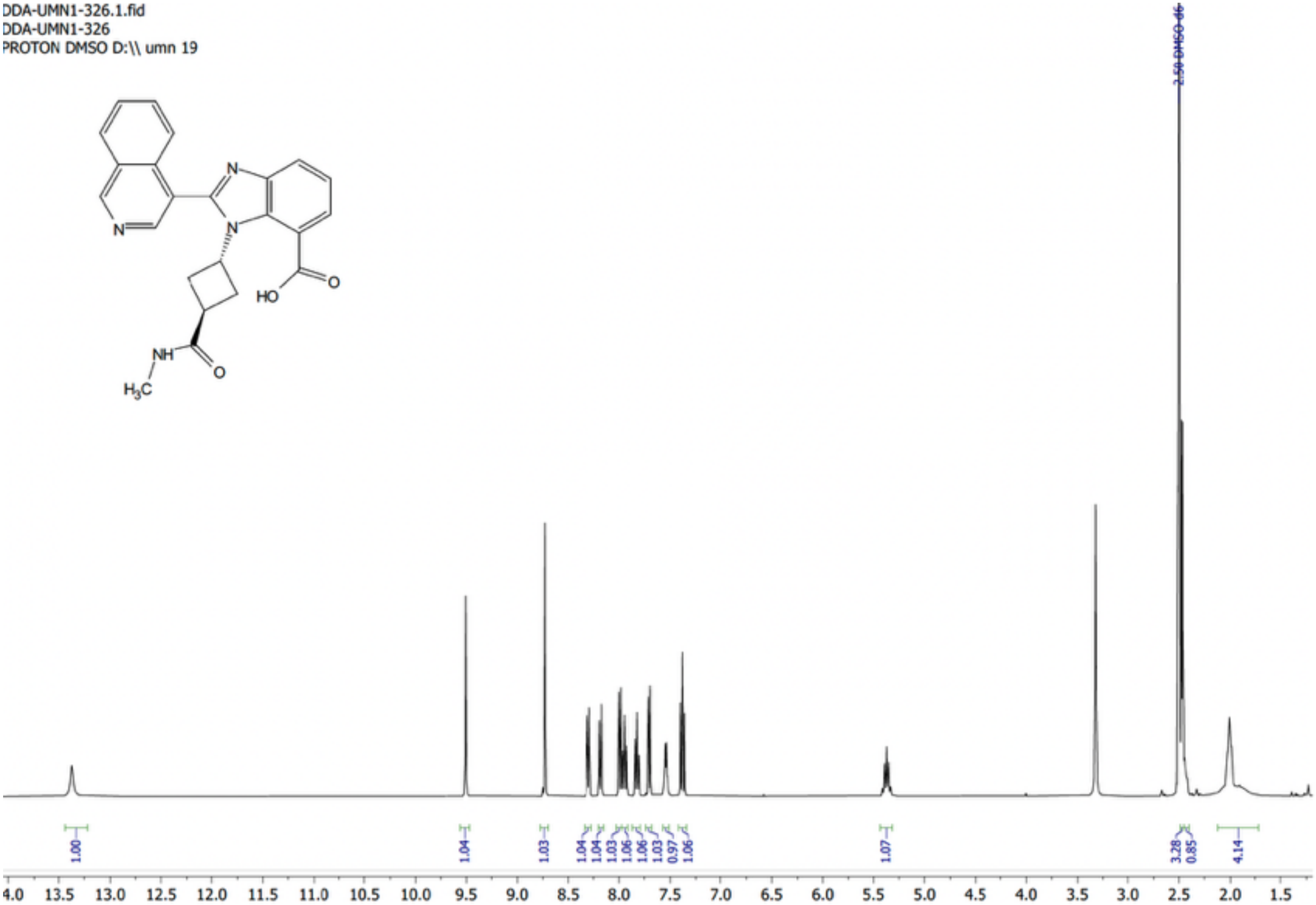

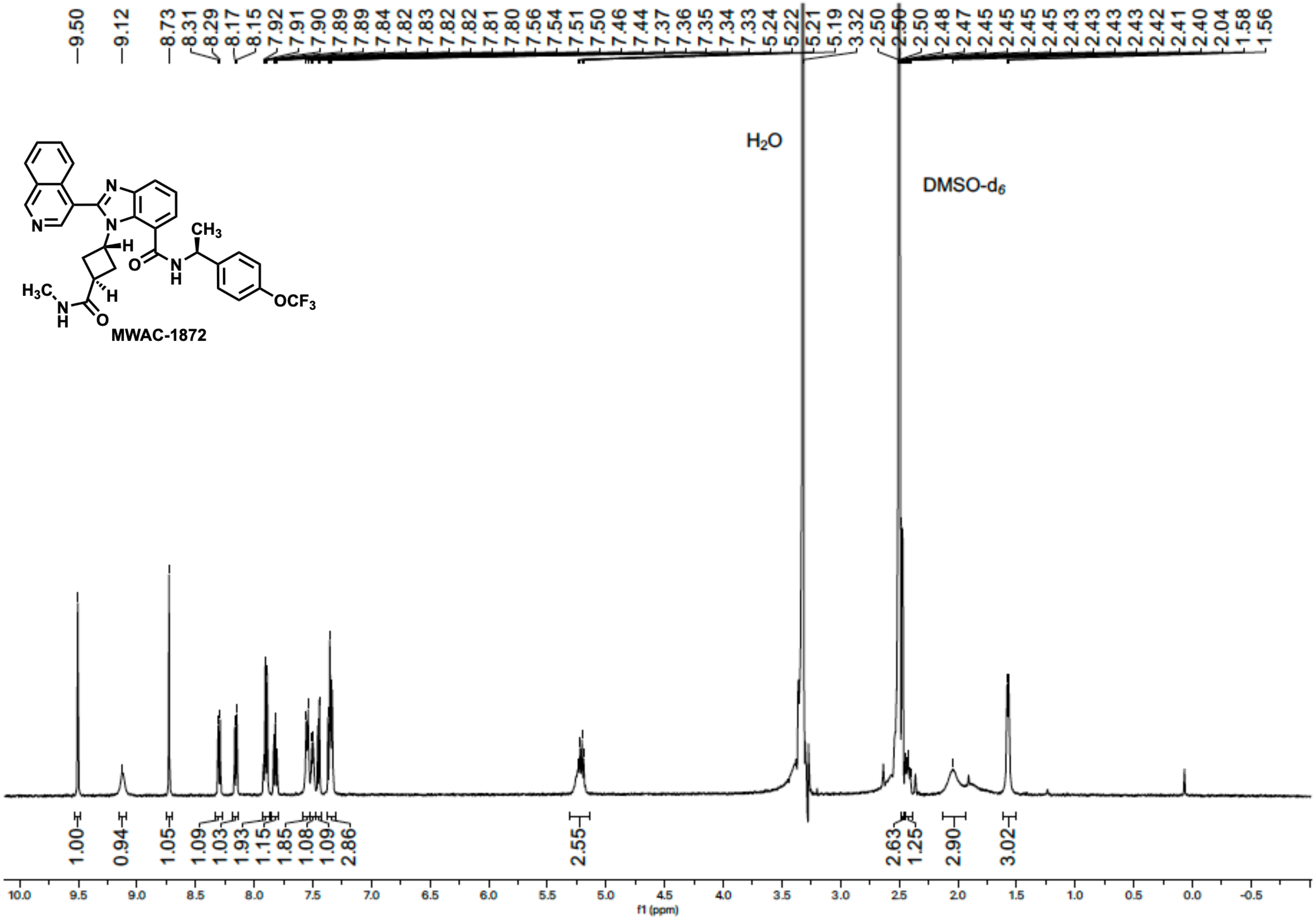

9.50 9.12 8.73 8.31 8.29 8.17 8.15 7.92 7.91 7.90 7.89 7.89 7.84 7.82 7.83 7.82 7.82 7.81 7.80 7.56 7.54 7.51 7.50 7.46 7.44 7.37 7.36 7.35 7.34 7.33 5.24 5.22 5.21 5.19 3.32 2.50 2.50 2.50 2.48 2.47 2.45 2.45 2.45 2.45 2.43 2.43 2.43 2.43 2.42 2.41 2.40 2.04 1.58 1.56
$H_2O$
DMSO-$d_6$
N
N
N
H
$CH_3$
O
N
H
$OCF_3$
H
$H_3C$
N
H
O
MWAC-1872
1.00 0.94 1.05 1.09 1.03 1.93 1.15 1.85 1.08 1.09 2.86 2.55 2.63 1.25 2.90 3.02
10.0 9.5 9.0 8.5 8.0 7.5 7.0 6.5 6.0 5.5 5.0 4.5 4.0 3.5 3.0 2.5 2.0 1.5 1.0 0.5 0.0 -0.5
f1 (ppm)

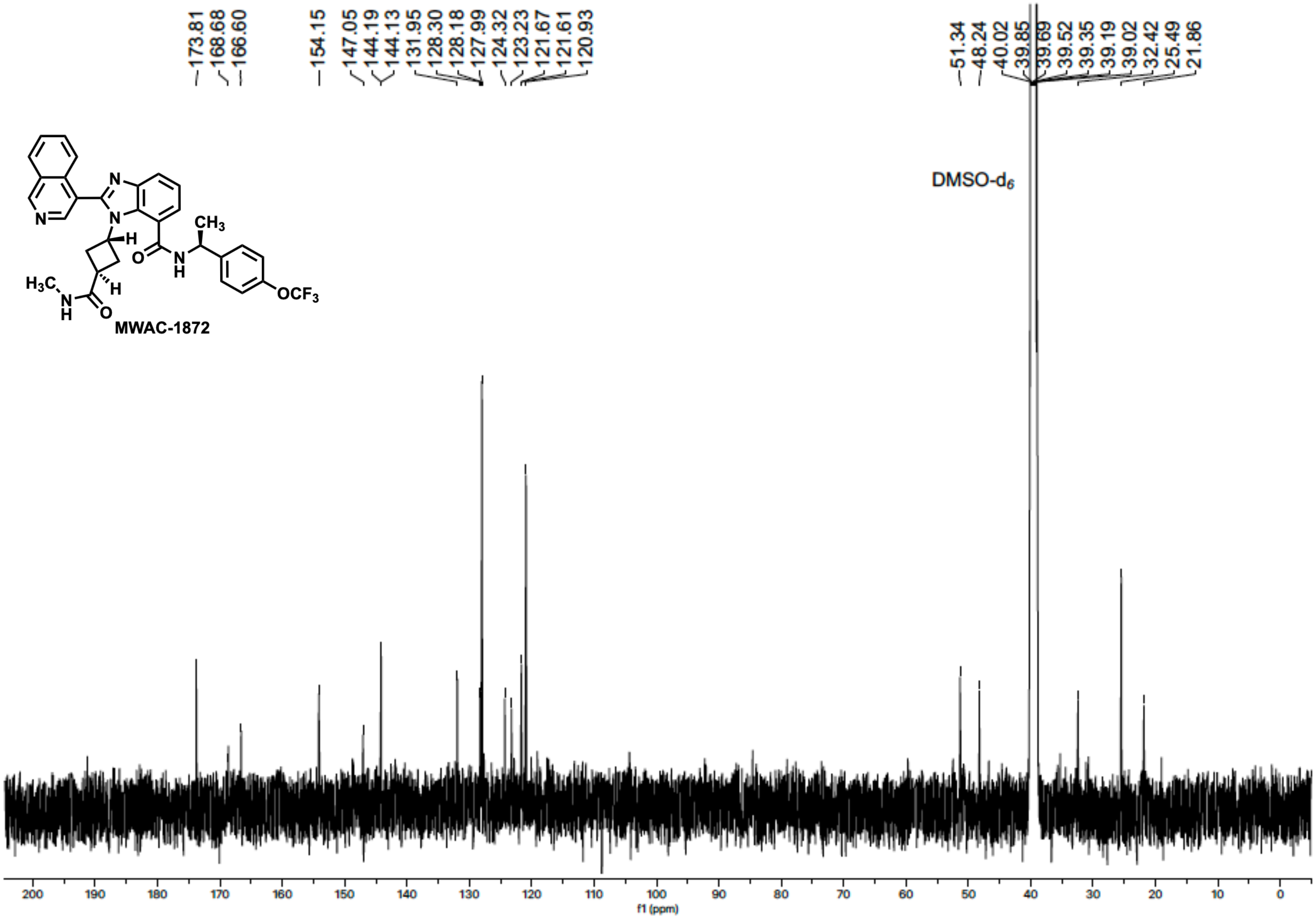

173.81
168.68
166.60
154.15
147.05
144.19
144.13
131.95
128.30
128.18
127.99
124.32
123.23
121.67
121.61
120.93
51.34
48.24
40.02
39.85
39.69
39.52
39.35
39.19
39.02
32.42
25.49
21.86
DMSO-$d_6$
N
N
N
H
$CH_3$
O
N
H
$OCF_3$
$H_3C$
N
H
O
H
MWAC-1872
200 190 180 170 160 150 140 130 120 110 100 90 80 70 60 50 40 30 20 10 0
f1 (ppm)

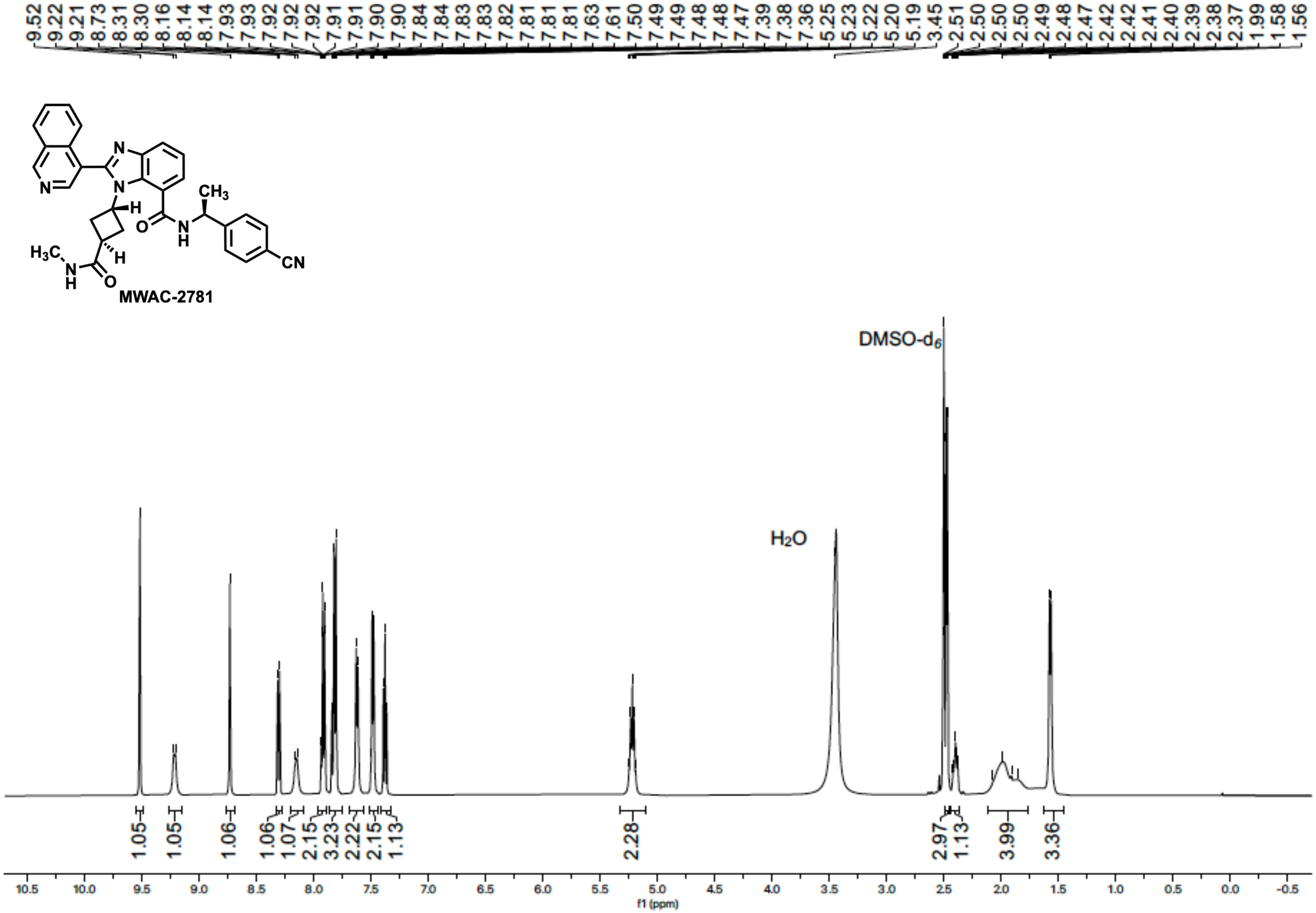

9.52 9.22 9.21 8.73 8.31 8.30 8.16 8.14 8.14 7.93 7.93 7.92 7.92 7.92 7.91 7.91 7.90 7.90 7.84 7.84 7.83 7.83 7.82 7.81 7.81 7.81 7.63 7.61 7.50 7.49 7.49 7.48 7.48 7.47 7.39 7.38 7.36 5.25 5.23 5.22 5.20 5.19 3.45 2.51 2.50 2.50 2.50 2.49 2.48 2.47 2.42 2.42 2.41 2.40 2.39 2.38 2.37 1.99 1.58 1.56
N
N
N
H
$CH_3$
O
N
H
CN
H
$H_3C$
N
H
O
MWAC-2781
DMSO-$d_6$
$H_2O$
1.05 1.05 1.06 1.06 1.07 2.15 3.23 2.22 2.15 1.13 2.28 2.97 1.13 3.99 3.36
10.5 10.0 9.5 9.0 8.5 8.0 7.5 7.0 6.5 6.0 5.5 5.0 4.5 4.0 3.5 3.0 2.5 2.0 1.5 1.0 0.5 0.0 -0.5
f1 (ppm)

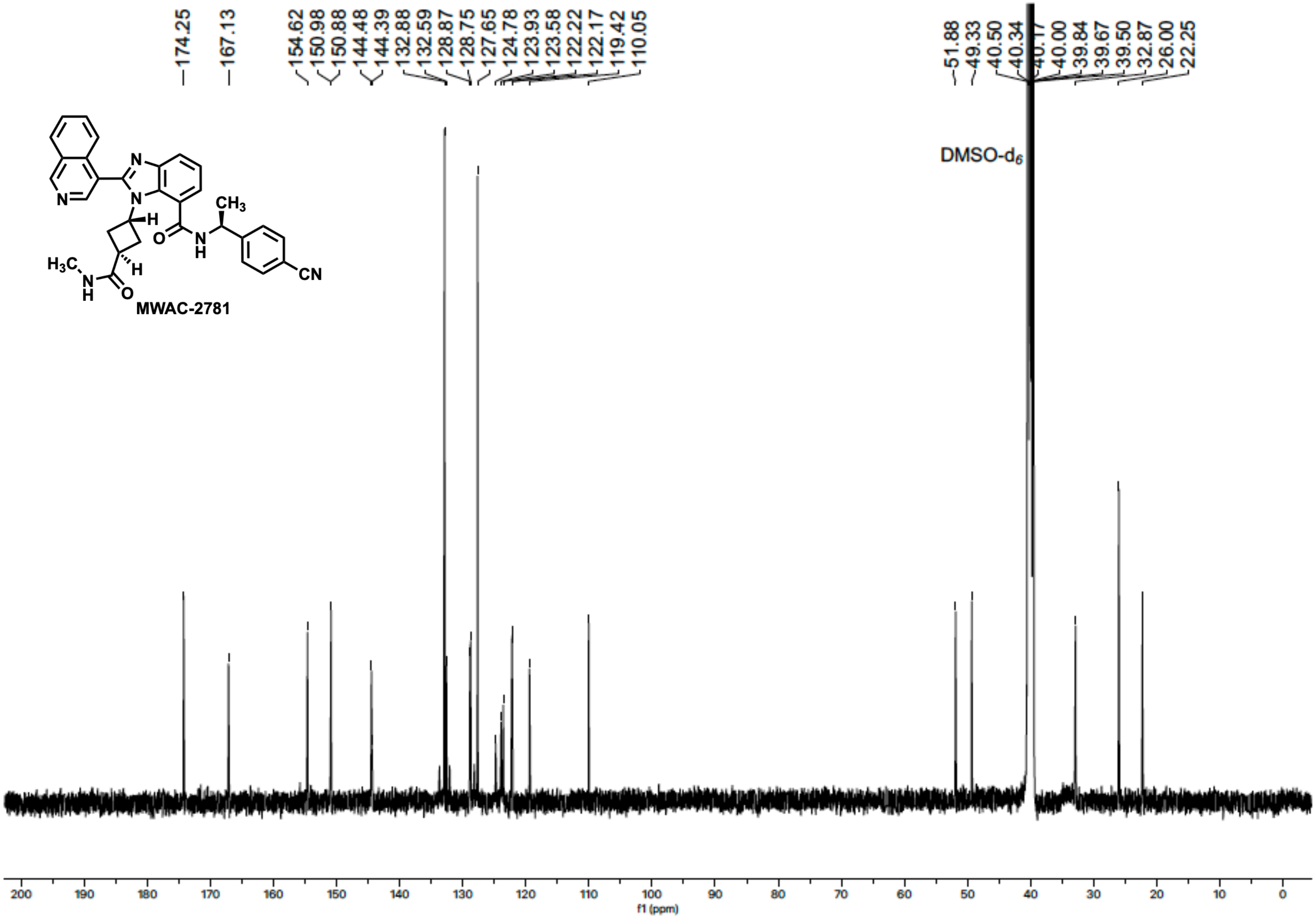

174.25
167.13
154.62
150.98
150.88
144.48
144.39
132.88
132.59
128.87
128.75
127.65
124.78
123.93
123.58
122.22
122.17
119.42
110.05
51.88
49.33
40.50
40.34
40.17
40.00
39.84
39.67
39.50
32.87
26.00
22.25
DMSO-$d_6$
N
N
N
H
H
O
N
H
$CH_3$
CN
$H_3C$
N
H
O
MWAC-2781
200 190 180 170 160 150 140 130 120 110 100 90 80 70 60 50 40 30 20 10 0
f1 (ppm)

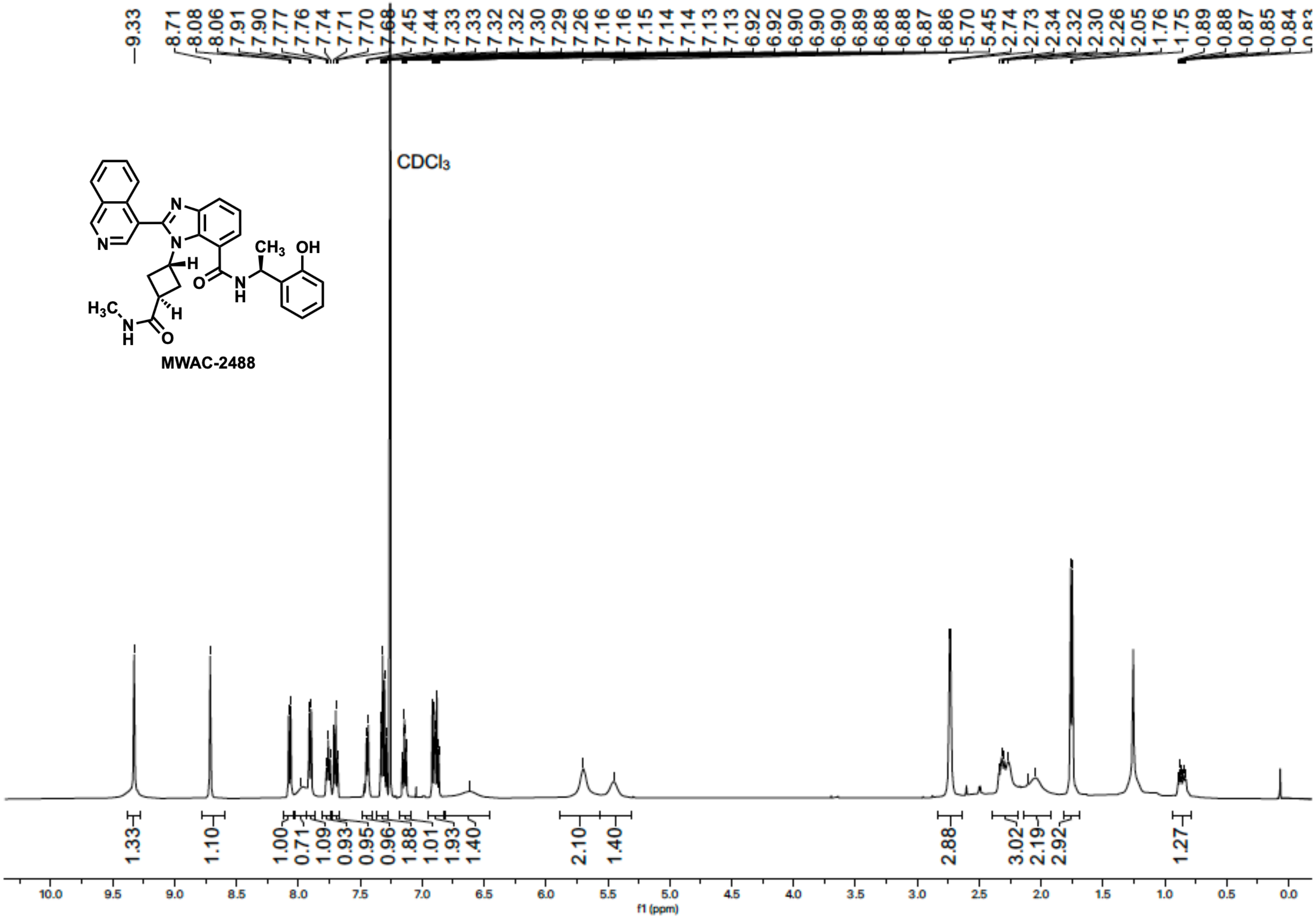

9.33
8.71
8.08
8.06
7.91
7.90
7.77
7.76
7.74
7.71
7.70
7.68
7.45
7.44
7.33
7.33
7.32
7.32
7.30
7.29
7.26
7.16
7.16
7.15
7.14
7.14
7.13
7.13
6.92
6.92
6.90
6.90
6.90
6.89
6.88
6.88
6.87
6.86
5.70
5.45
2.74
2.73
2.34
2.32
2.30
2.26
2.05
1.76
1.75
0.89
0.88
0.87
0.85
0.84
$CDCl_3$
N
N
N
H
$CH_3$
OH
O
N
H
H
$H_3C$
N
H
O
MWAC-2488
1.33
1.10
1.00
0.71
1.09
0.93
0.95
0.96
1.88
1.01
1.93
1.40
2.10
1.40
2.88
3.02
2.19
2.92
1.27
10.0
9.5
9.0
8.5
8.0
7.5
7.0
6.5
6.0
5.5
5.0
4.5
4.0
3.5
3.0
2.5
2.0
1.5
1.0
0.5
0.0
f1 (ppm)

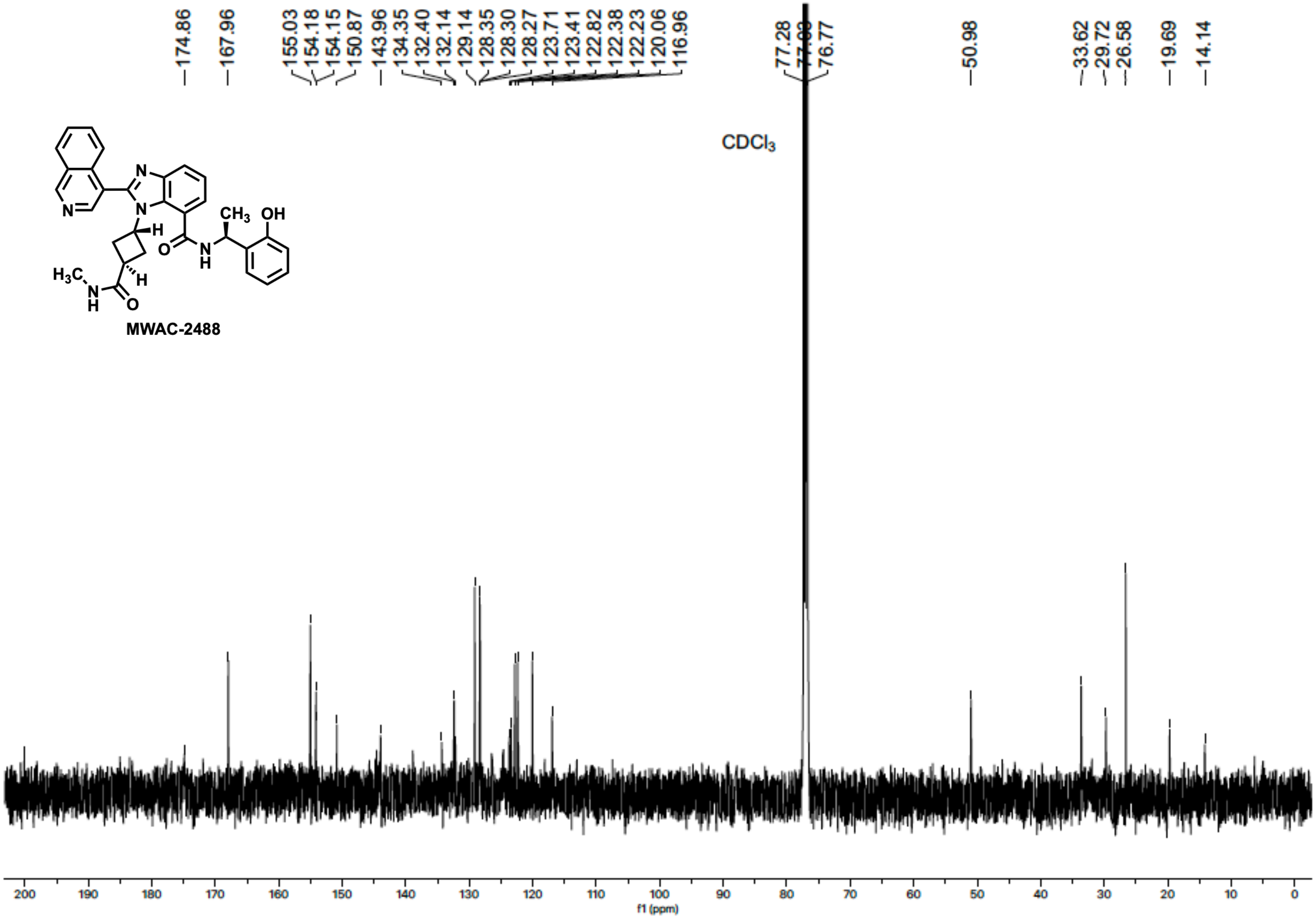

174.86
167.96
155.03
154.18
154.15
150.87
143.96
134.35
132.40
132.14
129.14
128.35
128.30
128.27
123.71
123.41
122.82
122.38
122.23
120.06
116.96
77.28
77.03
76.77
50.98
33.62
29.72
26.58
19.69
14.14
$CDCl_3$
N
N
N
H
$CH_3$
OH
O
N
H
$H_3C$
N
H
H
O
MWAC-2488
200 190 180 170 160 150 140 130 120 110 100 90 80 70 60 50 40 30 20 10 0
f1 (ppm)

SPC-UMN-139_400MHz_DMSO

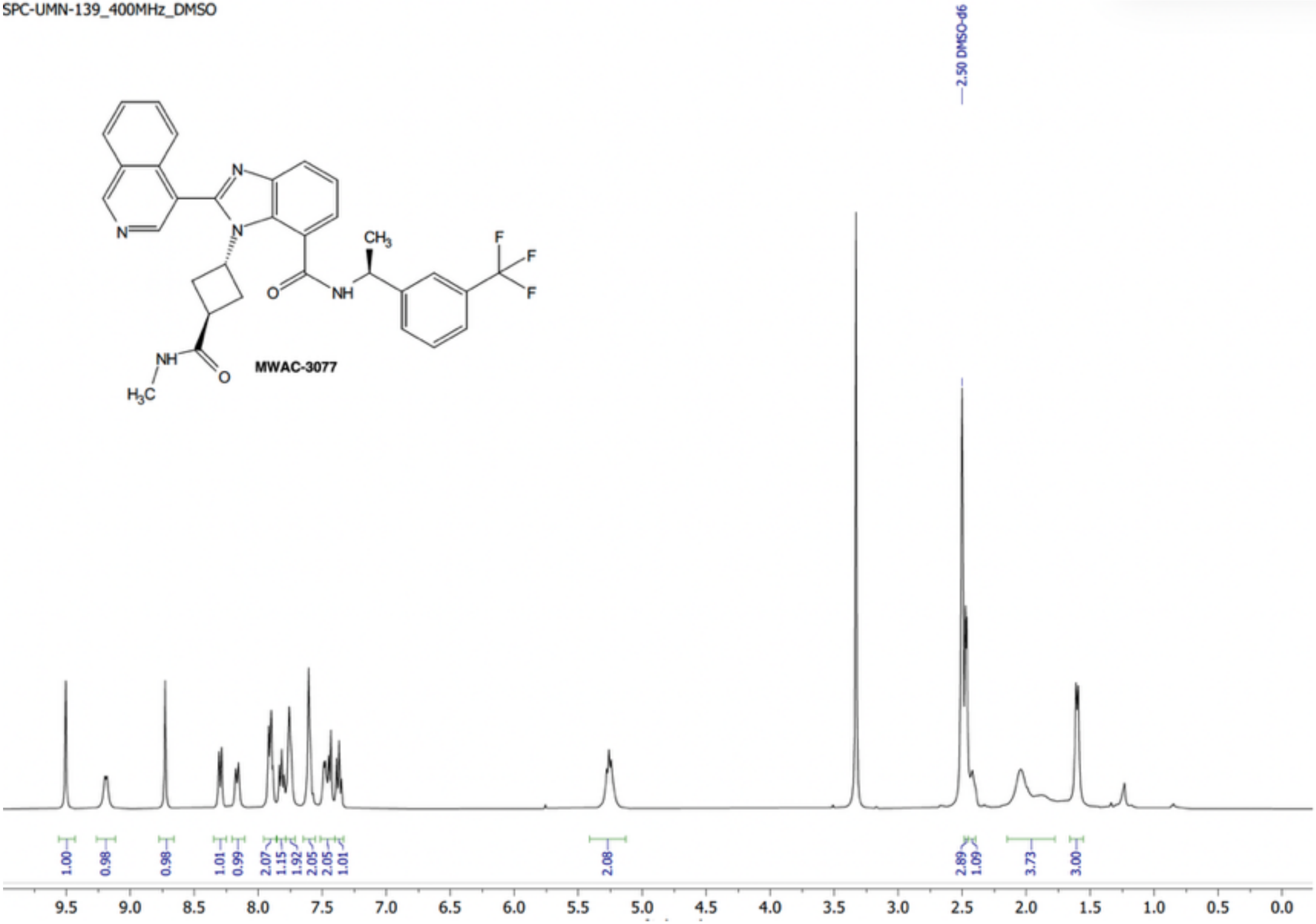

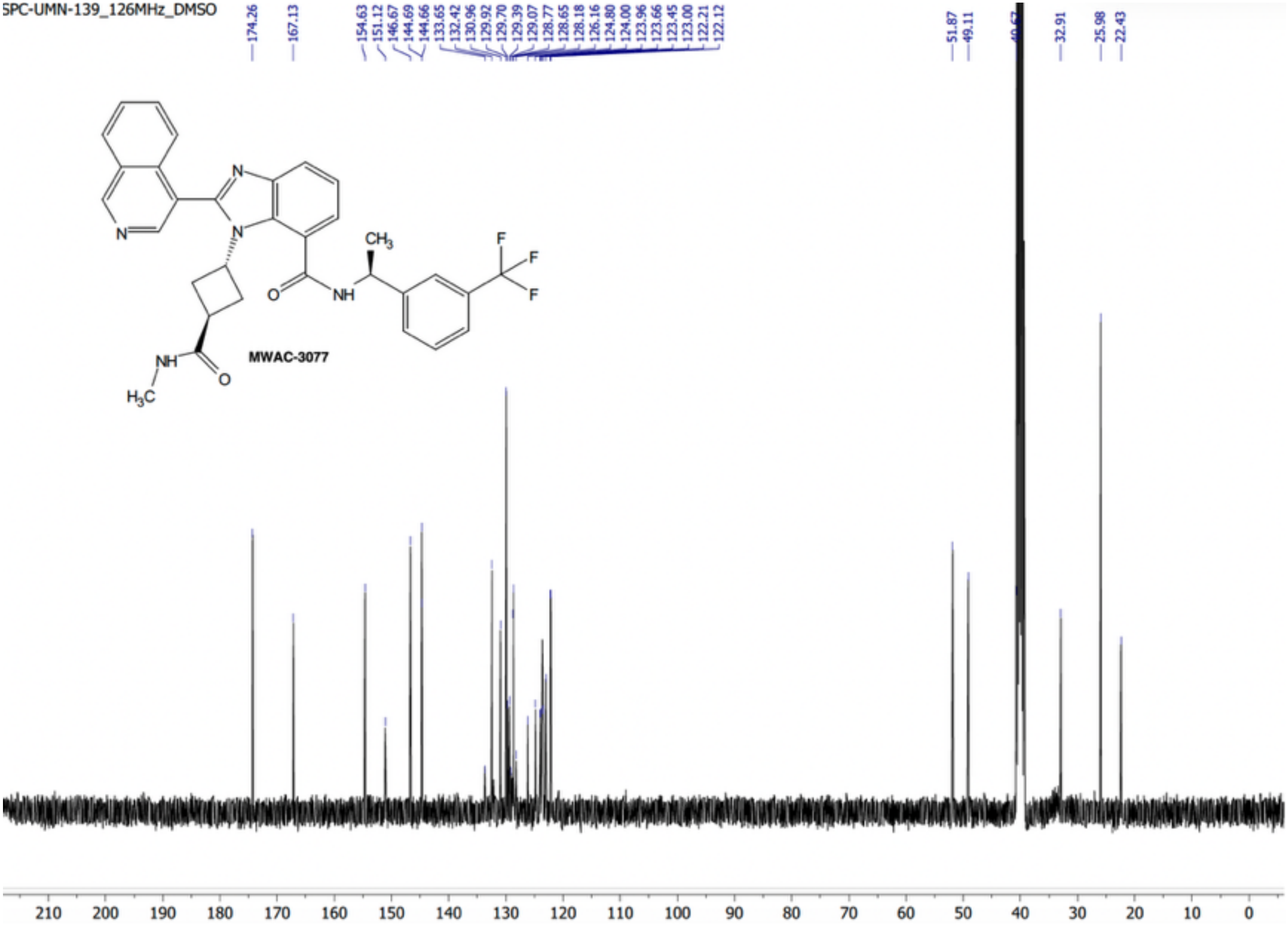

SPC-UMN-139_126MHz_DMSO
174.26
167.13
154.63
151.12
146.67
144.69
144.66
133.65
132.42
130.96
129.92
129.70
129.39
129.07
128.77
128.65
128.18
126.16
124.80
124.00
123.96
123.66
123.45
123.00
122.21
122.12
51.87
49.11
40.67
32.91
25.98
22.43
N
N
N
$CH_3$
O
NH
F
F
F
NH
O
$H_3C$
MWAC-3077
210 200 190 180 170 160 150 140 130 120 110 100 90 80 70 60 50 40 30 20 10 0

SPC-UMN-140_400MHz_DMSO

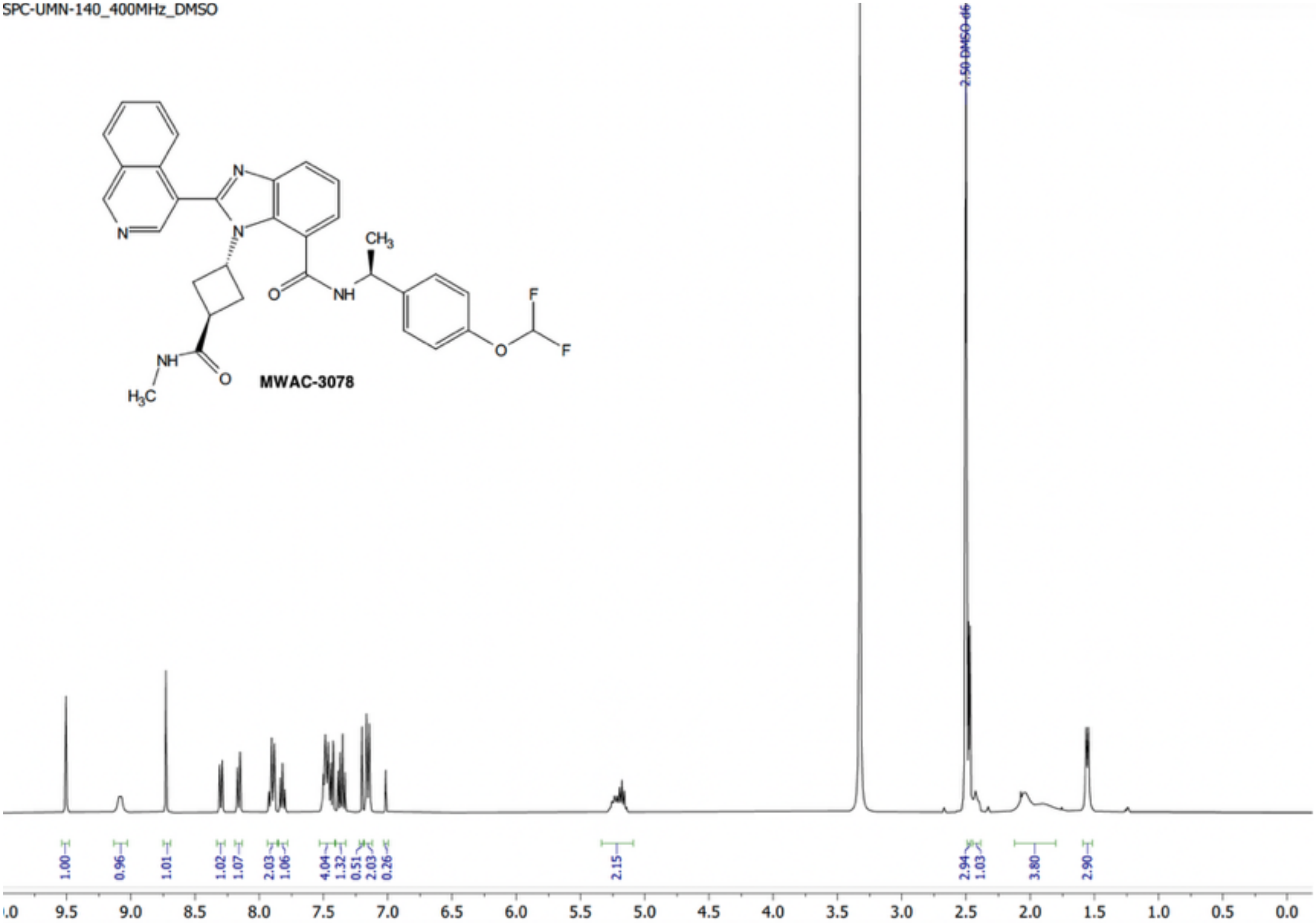

SPC-UMN-140_126MHz_DMSO

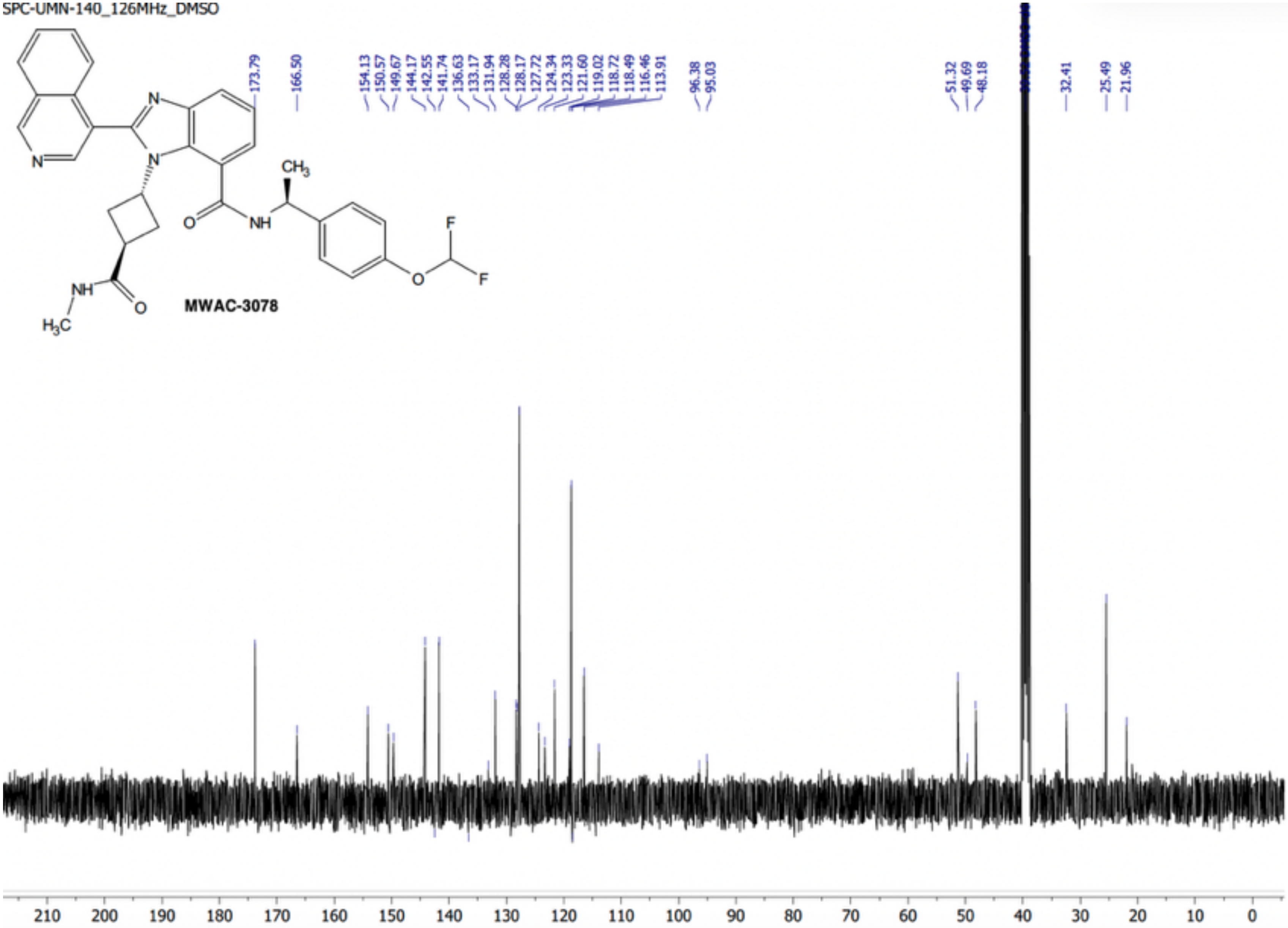

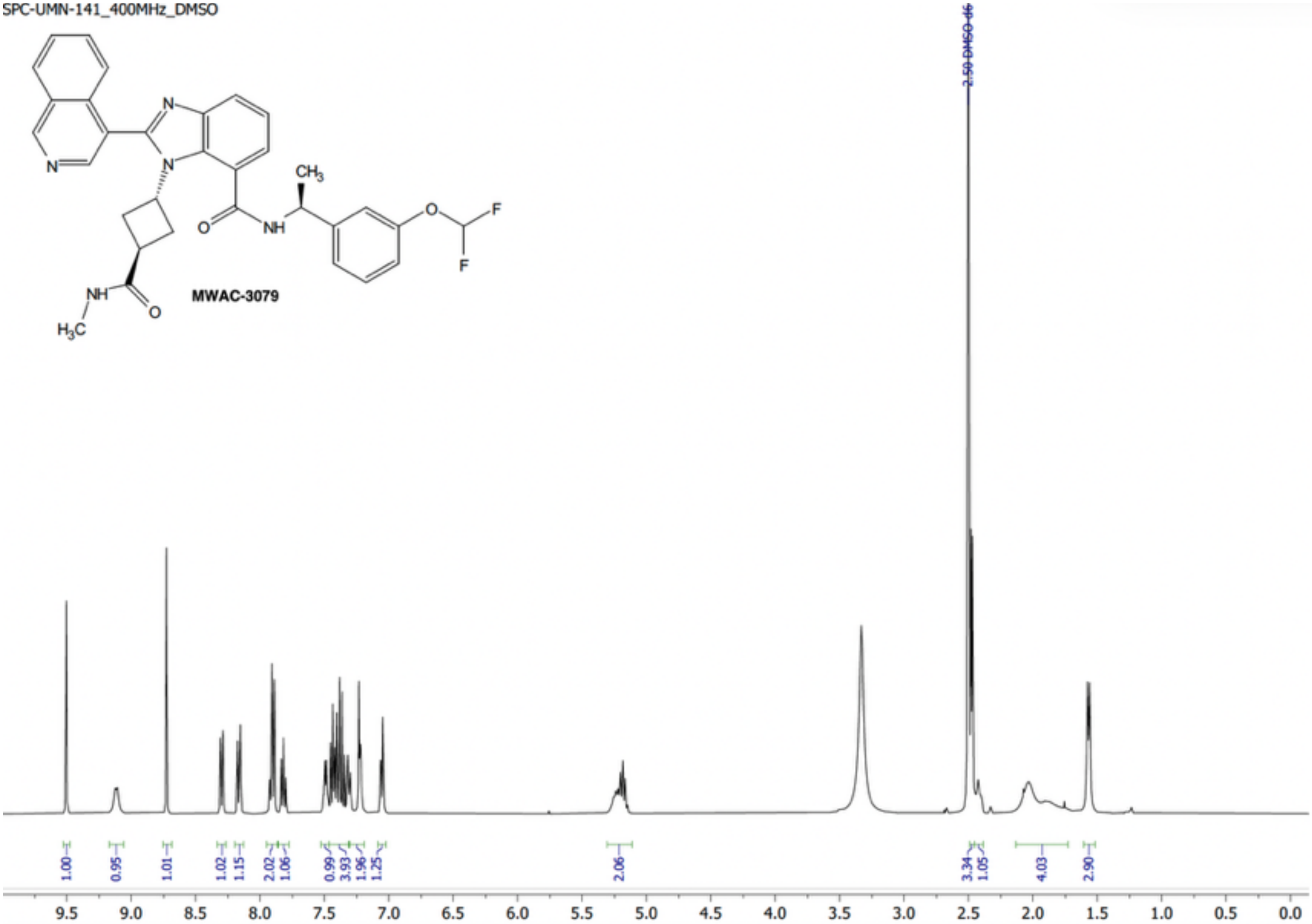

SPC-UMN-141_400MHz_DMSO
N
N
N
$CH_3$
O
NH
O
F
F
NH
O
$H_3C$
MWAC-3079
2.50 DMSO-d6
1.00
0.95
1.01
1.02
1.15
2.02
1.06
0.99
3.93
1.96
1.25
2.06
3.34
1.05
4.03
2.90
9.5 9.0 8.5 8.0 7.5 7.0 6.5 6.0 5.5 5.0 4.5 4.0 3.5 3.0 2.5 2.0 1.5 1.0 0.5 0.0

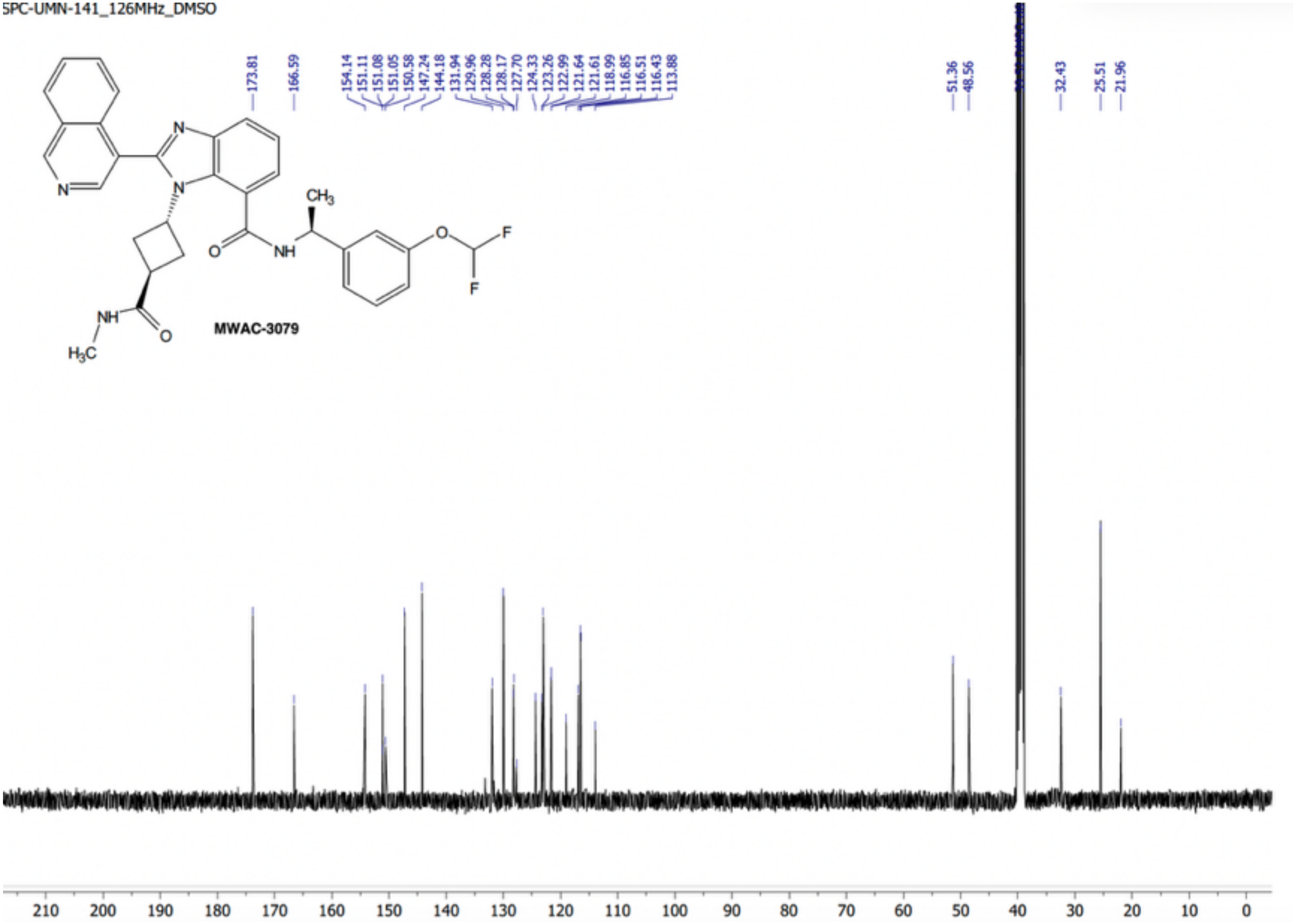

SPC-UMN-141_126MHz_DMSO
173.81
166.59
154.14
151.11
151.08
151.05
150.58
147.24
144.18
131.94
129.96
128.28
128.17
127.70
124.33
123.26
122.99
121.64
121.61
118.99
116.85
116.51
116.43
113.88
51.36
48.56
32.43
25.51
21.96
N
N
N
$CH_3$
O
NH
O
F
F
NH
O
$H_3C$
MWAC-3079
210 200 190 180 170 160 150 140 130 120 110 100 90 80 70 60 50 40 30 20 10 0

SPC-UMN-145_400MHz_DMSO

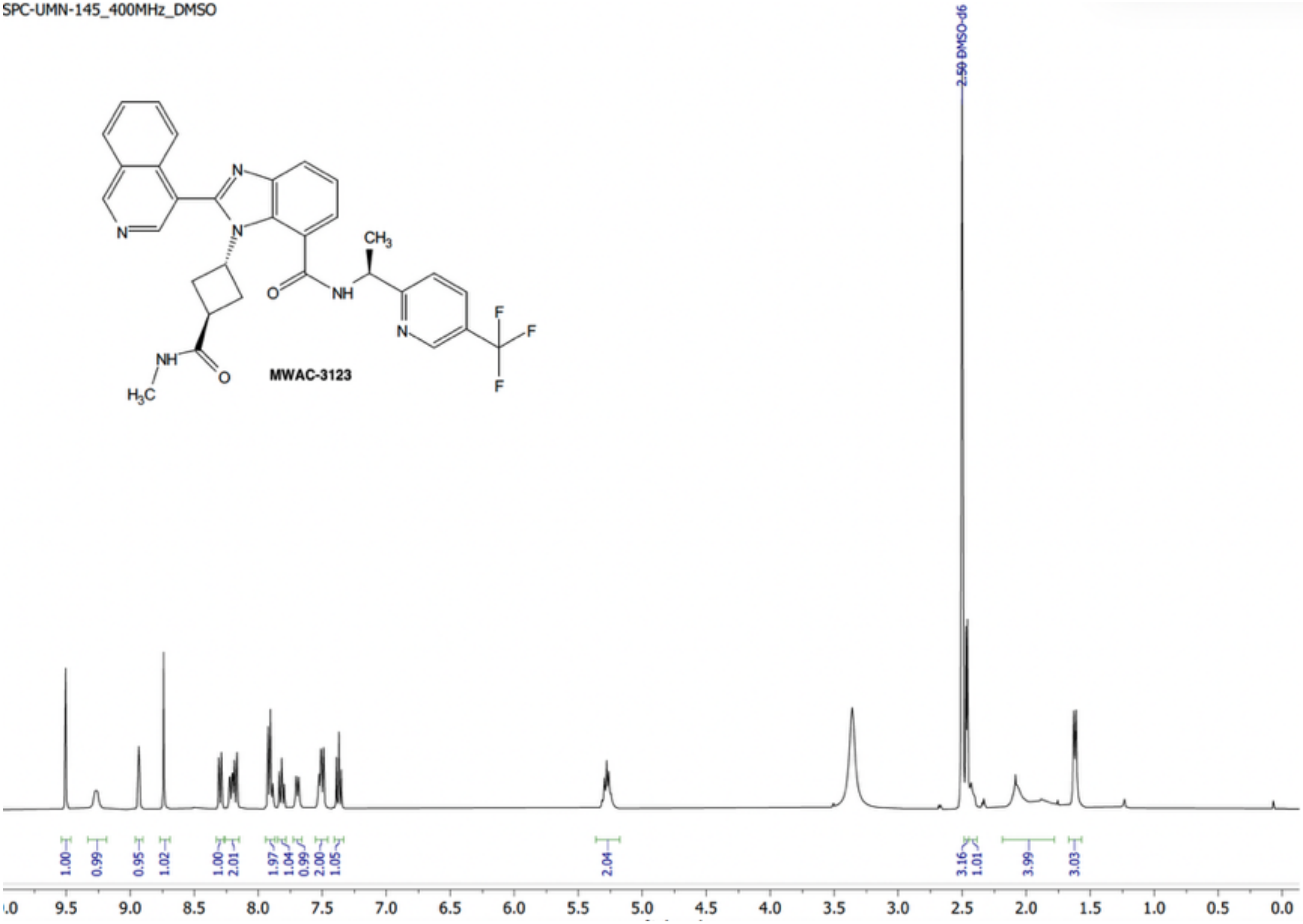

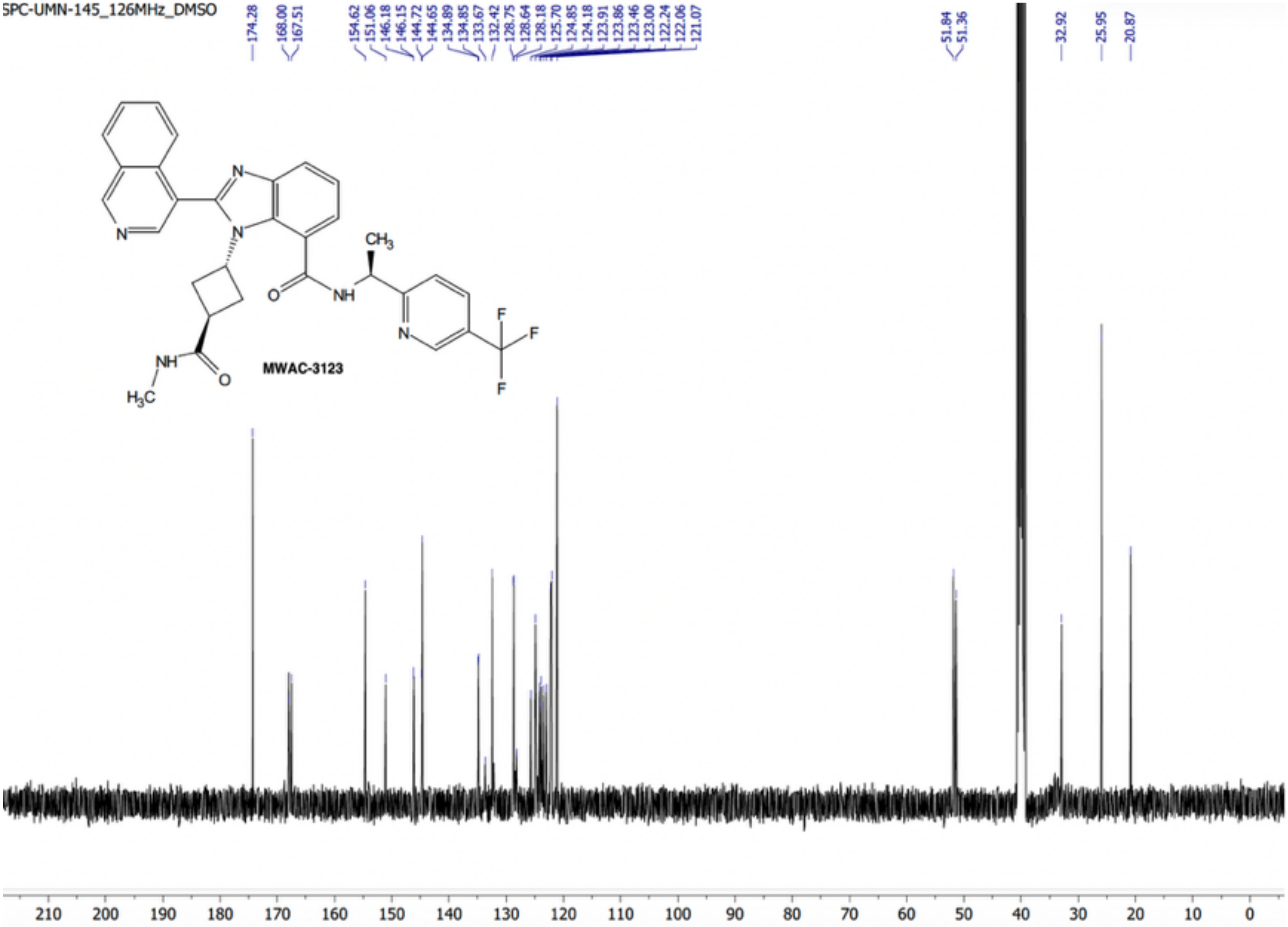

SPC-UMN-145_126MHz_DMSO
174.28
168.00
167.51
154.62
151.06
146.18
146.15
144.72
144.65
134.89
134.85
133.67
132.42
128.75
128.64
128.18
125.70
124.85
124.18
123.91
123.86
123.46
123.00
122.24
122.06
121.07
51.84
51.36
32.92
25.95
20.87
N
N
N
$CH_3$
O
NH
N
F
F
F
NH
O
$H_3C$
MWAC-3123
210 200 190 180 170 160 150 140 130 120 110 100 90 80 70 60 50 40 30 20 10 0

SPC-UMN1-155_400MHz_DMSO

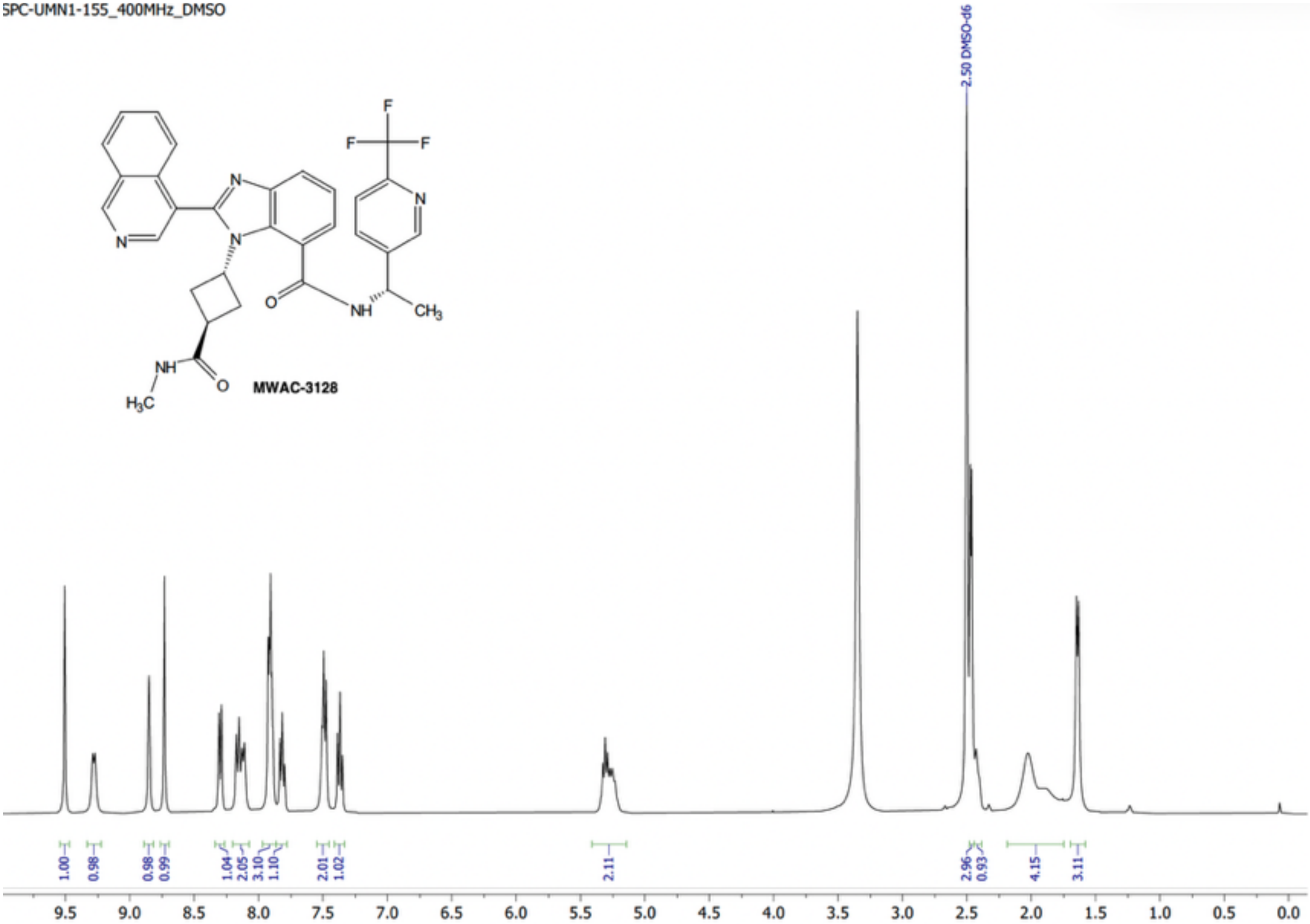

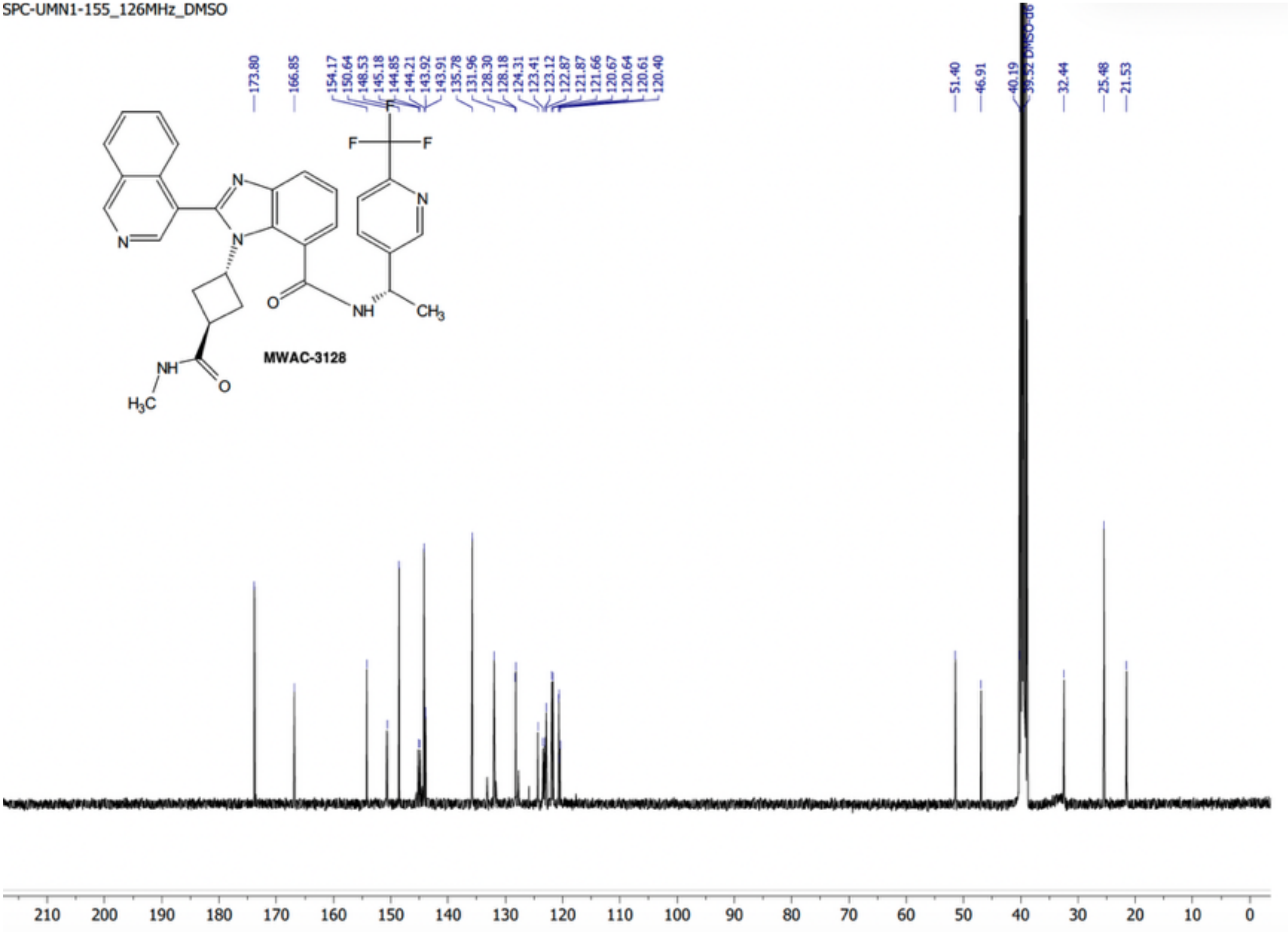

SPC-UMN1-155_126MHz_DMSO
173.80
166.85
154.17
150.64
148.53
145.18
144.85
144.21
143.92
143.91
135.78
131.96
128.30
128.18
124.31
123.41
123.12
122.87
121.87
121.66
120.67
120.64
120.61
120.40
51.40
46.91
40.19
39.52 DMSO-d6
32.44
25.48
21.53
F
F
F
N
N
N
N
O
NH
$CH_3$
NH
O
$H_3C$
MWAC-3128
210 200 190 180 170 160 150 140 130 120 110 100 90 80 70 60 50 40 30 20 10 0

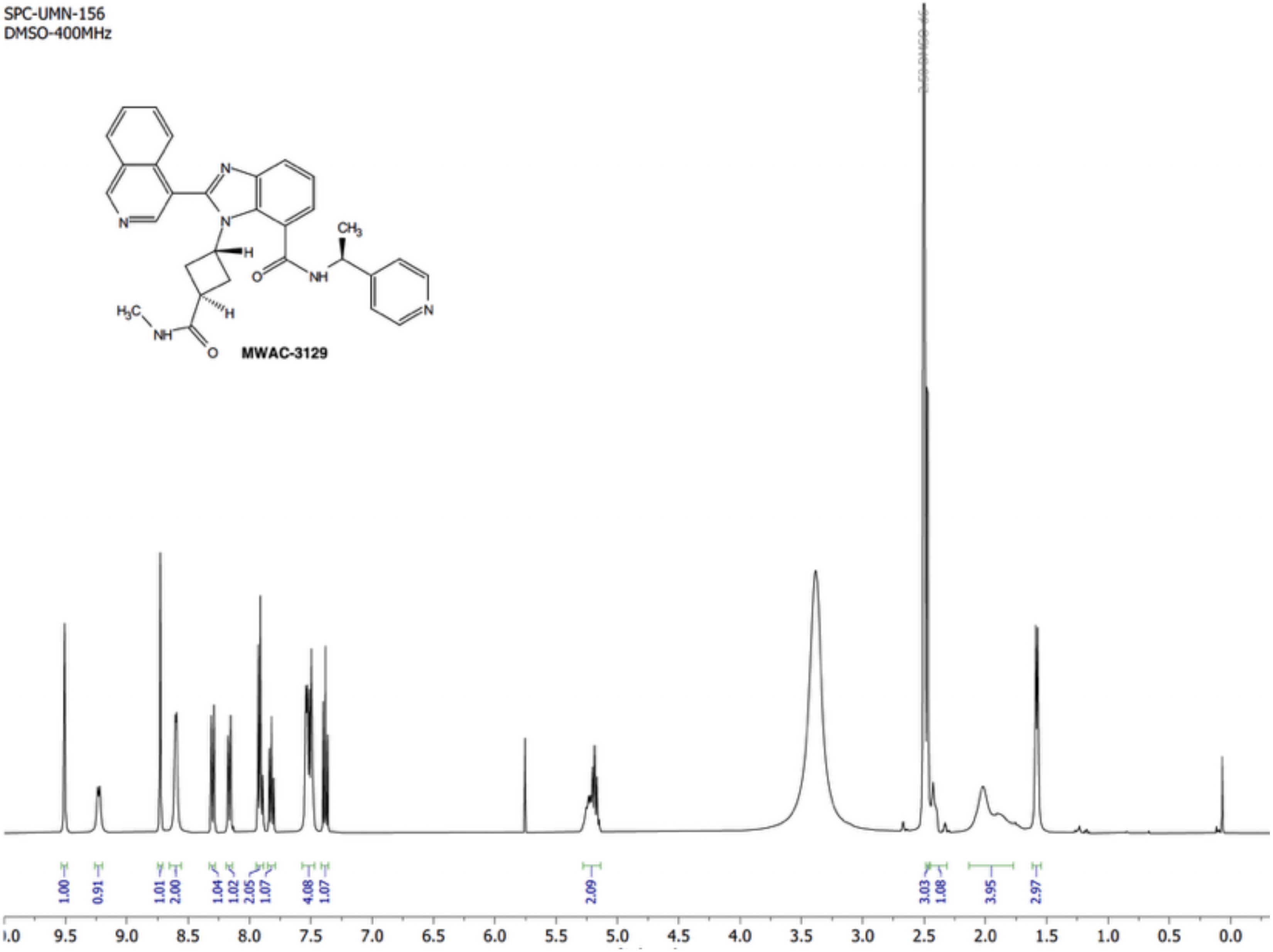

SPC-UMN-156
DMSO-400MHz
N
N
N
H
H
O
NH
$CH_3$
N
$H_3C$
NH
O
MWAC-3129
2.50 DMSO-d6
1.00
0.91
1.01
2.00
1.04
1.02
2.05
1.07
4.08
1.07
2.09
3.03
1.08
3.95
2.97
9.5 9.0 8.5 8.0 7.5 7.0 6.5 6.0 5.5 5.0 4.5 4.0 3.5 3.0 2.5 2.0 1.5 1.0 0.5 0.0

SPC-UMN-156
DMSO-376MHz

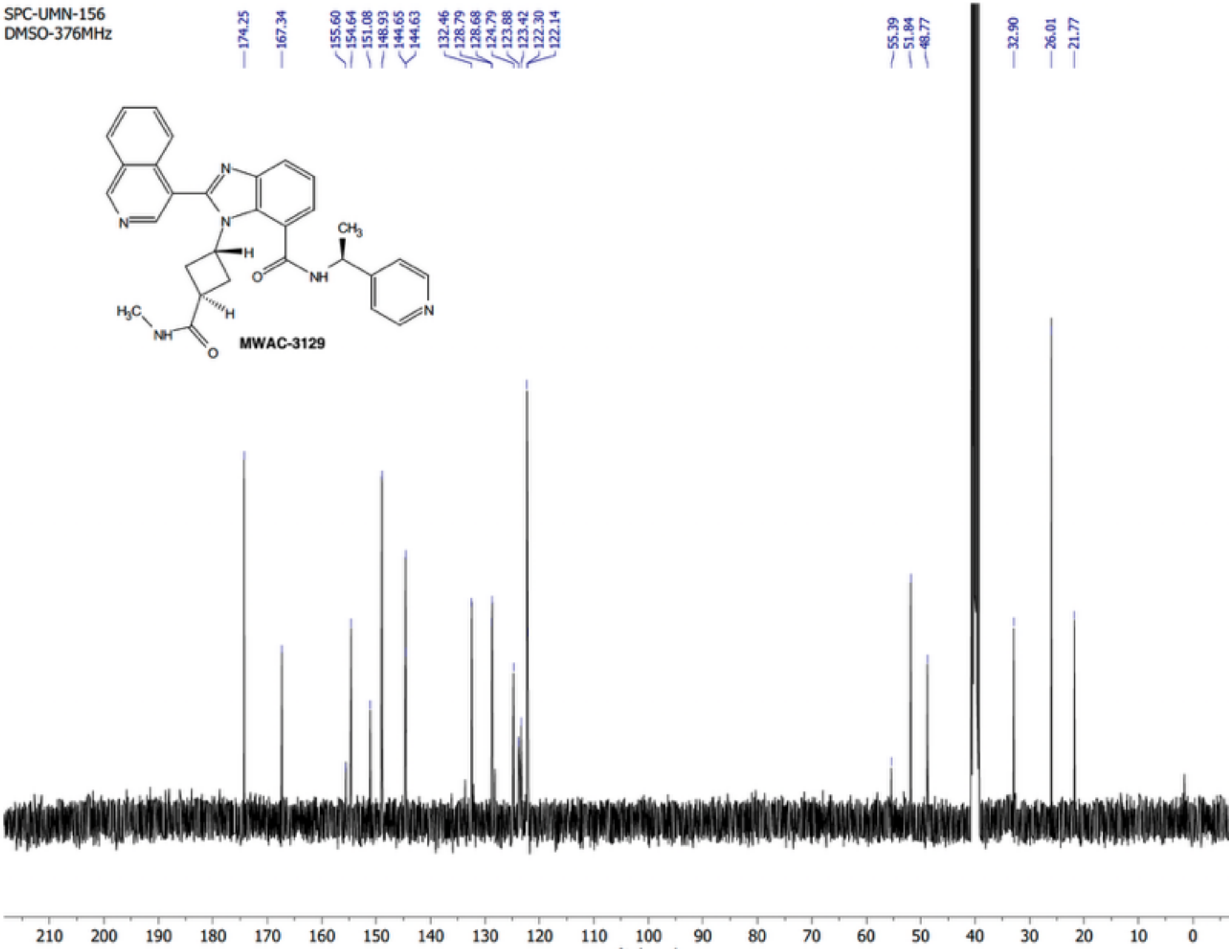

SPC-UMN-157_400MHz_DMSO

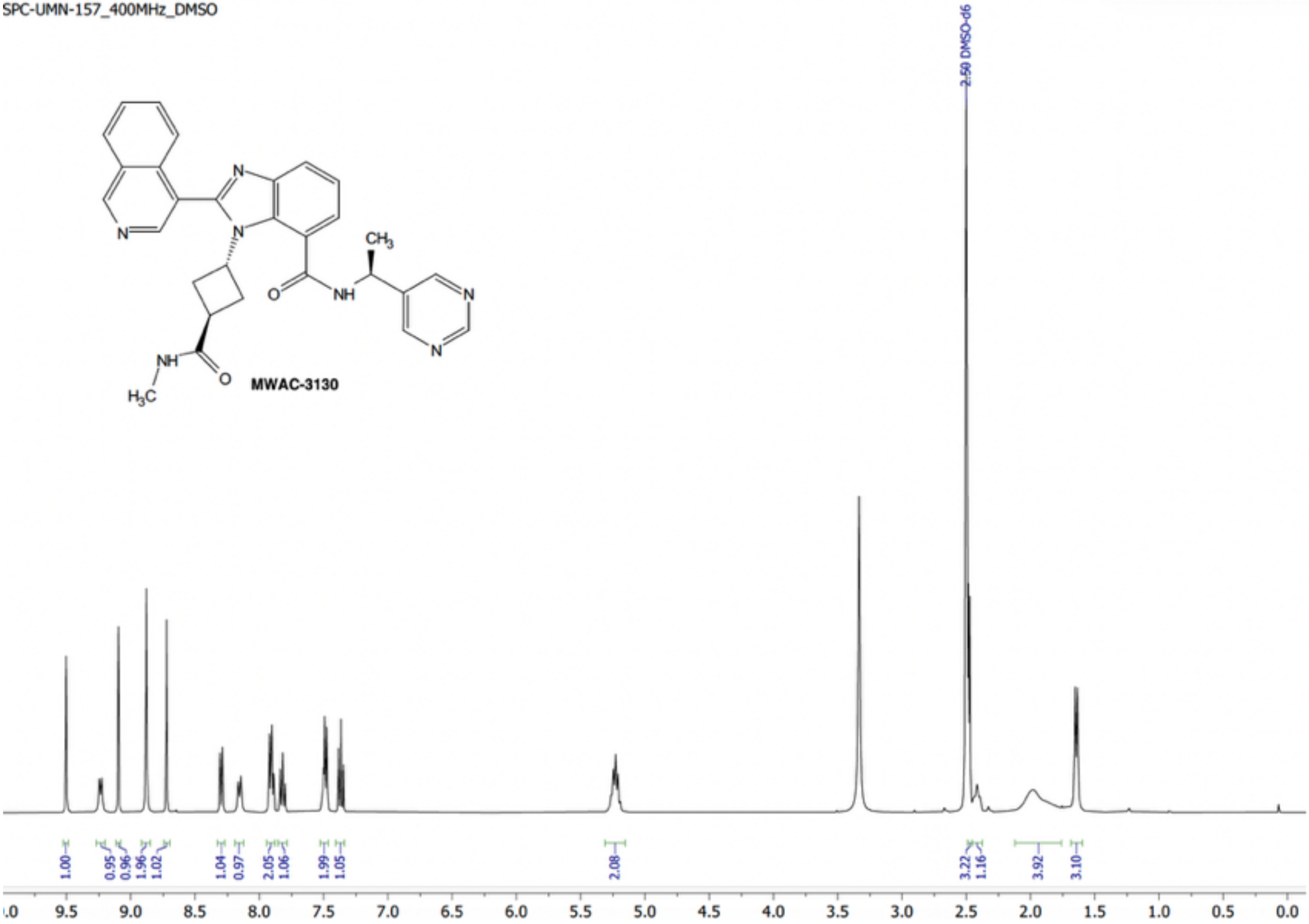

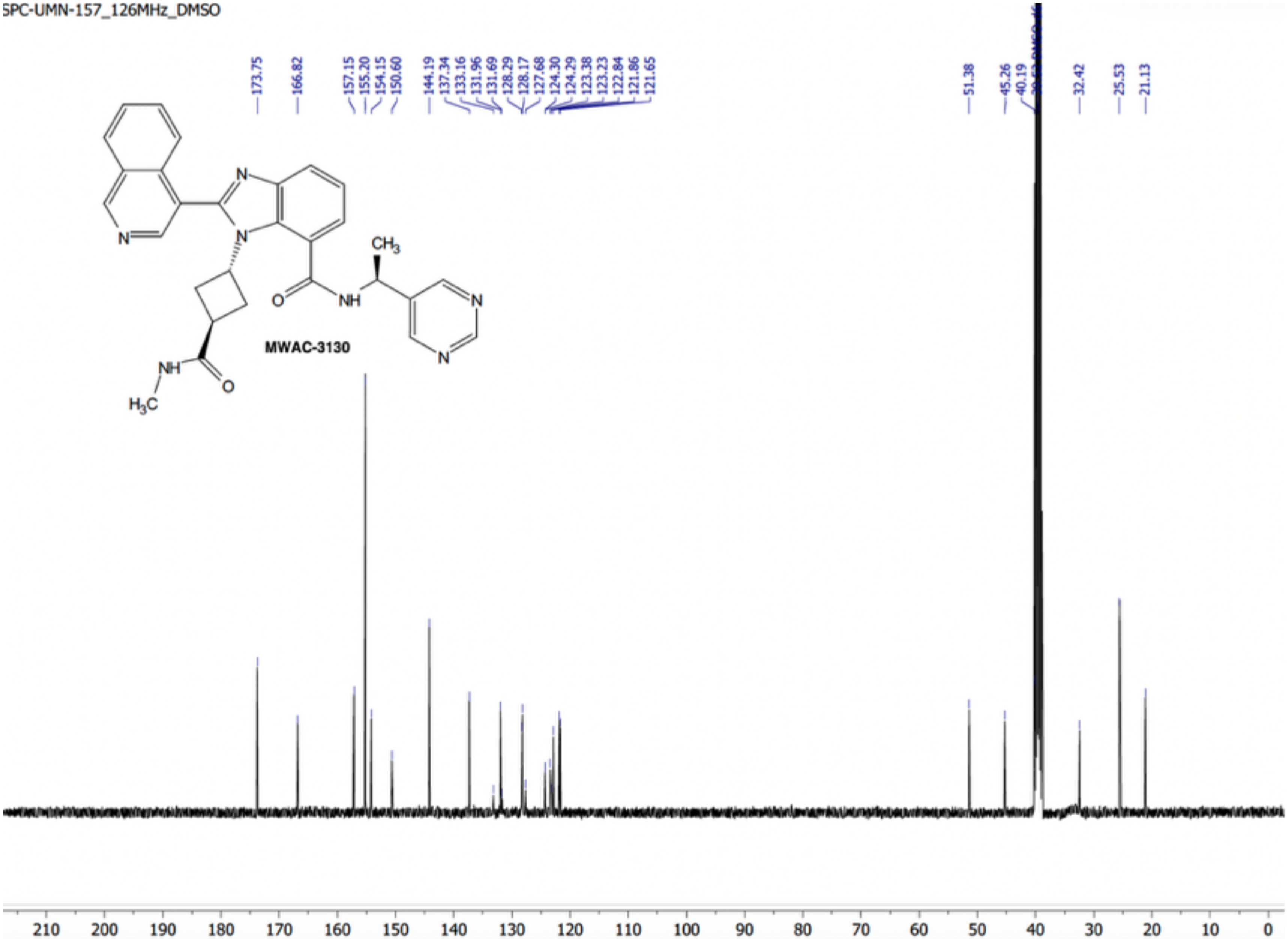

SPC-UMN-157_126MHz_DMSO
173.75
166.82
157.15
155.20
154.15
150.60
144.19
137.34
133.16
131.96
131.69
128.29
128.17
127.68
124.30
124.29
123.38
123.23
122.84
121.86
121.65
51.38
45.26
40.19
39.52 DMSO-d6
32.42
25.53
21.13
N
N
N
$CH_3$
O
NH
N
N
NH
O
$H_3C$
MWAC-3130
210 200 190 180 170 160 150 140 130 120 110 100 90 80 70 60 50 40 30 20 10 0

SPC-UMN-158_DMSO_400MHz

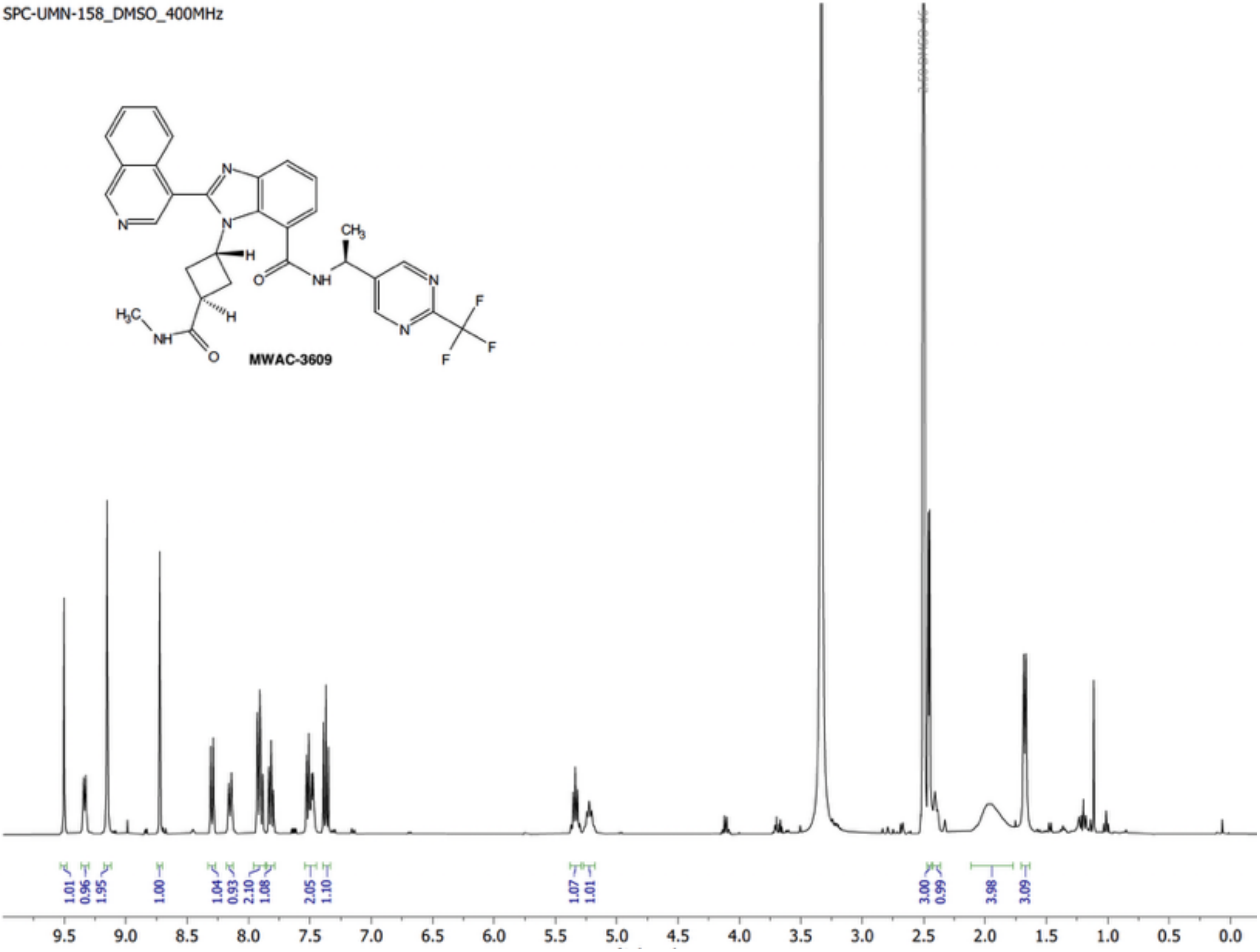


**MWAC-3609**

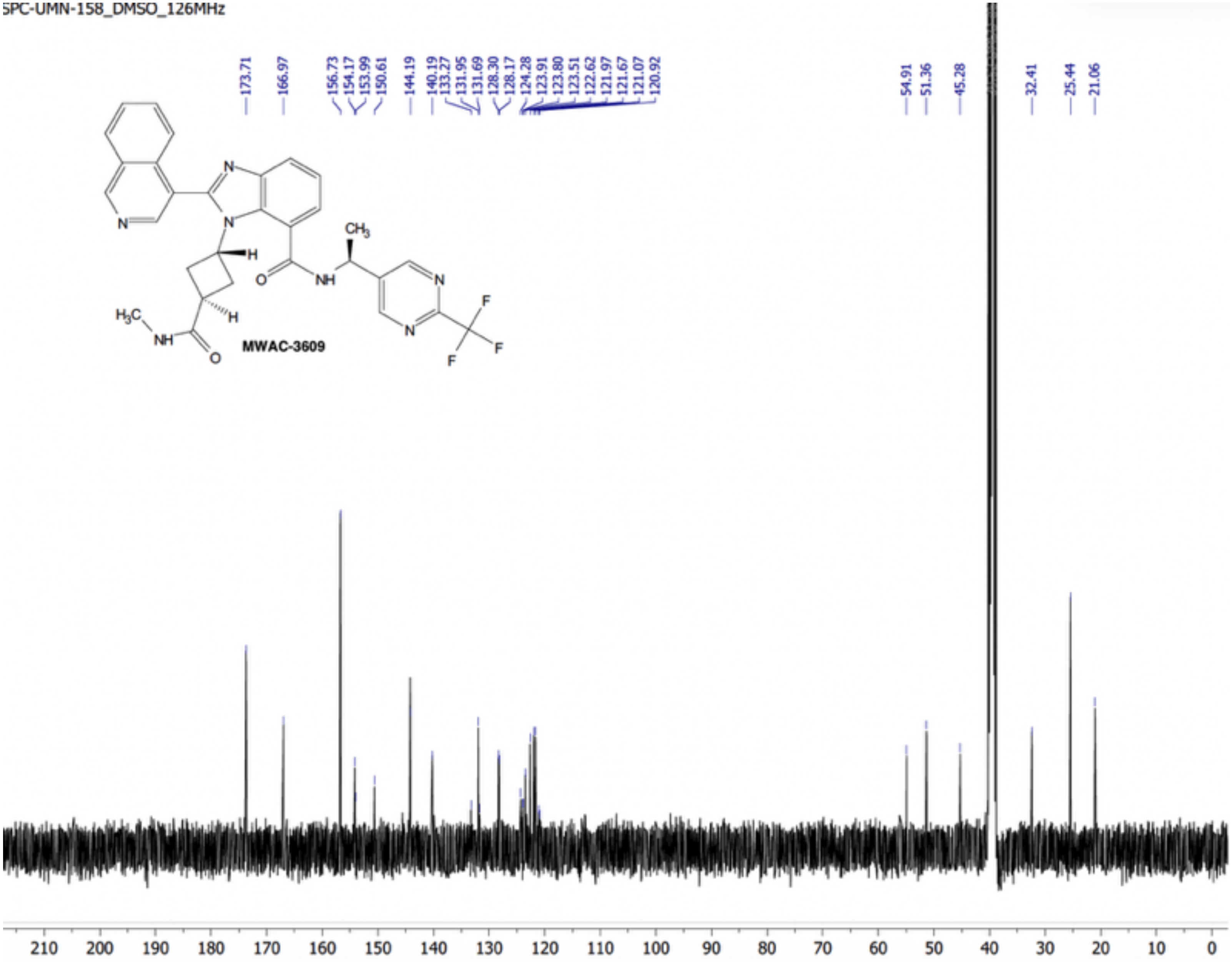

SPC-UMN-158_DMSO_126MHz
173.71
166.97
156.73
154.17
153.99
150.61
144.19
140.19
133.27
131.95
131.69
128.30
128.17
124.28
123.91
123.80
123.51
122.62
121.97
121.67
121.07
120.92
54.91
51.36
45.28
32.41
25.44
21.06
N
N
N
H
H
O
NH
$CH_3$
N
N
F
F
F
$H_3C$
NH
O
MWAC-3609
210 200 190 180 170 160 150 140 130 120 110 100 90 80 70 60 50 40 30 20 10 0

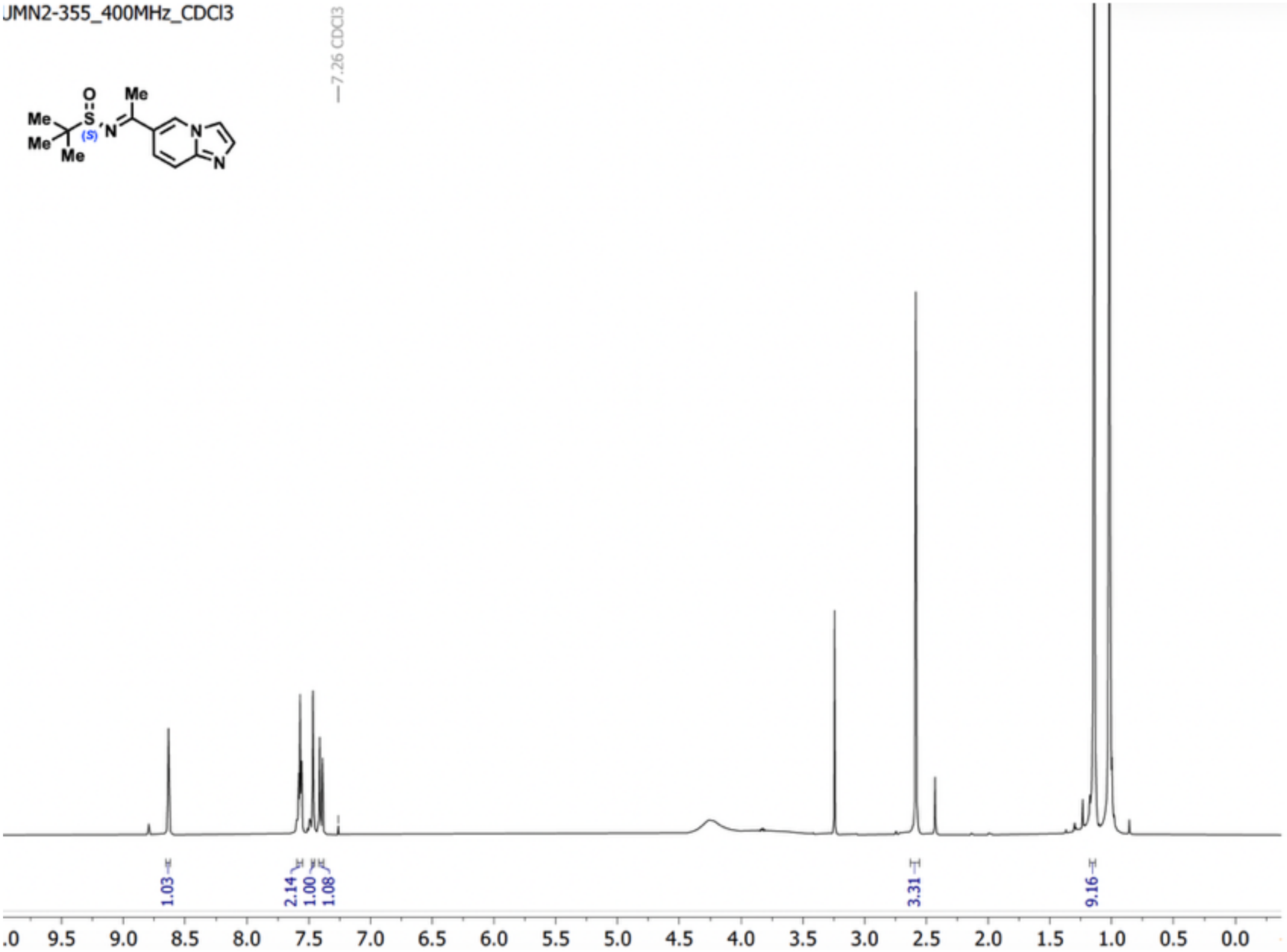

JMN2-355_400MHz_CDCl3
—7.26 CDCl3
O
Me
Me
S
(S)
N
N
Me
Me
N
1.03
2.14
1.00
1.08
3.31
9.16
.0 9.5 9.0 8.5 8.0 7.5 7.0 6.5 6.0 5.5 5.0 4.5 4.0 3.5 3.0 2.5 2.0 1.5 1.0 0.5 0.0

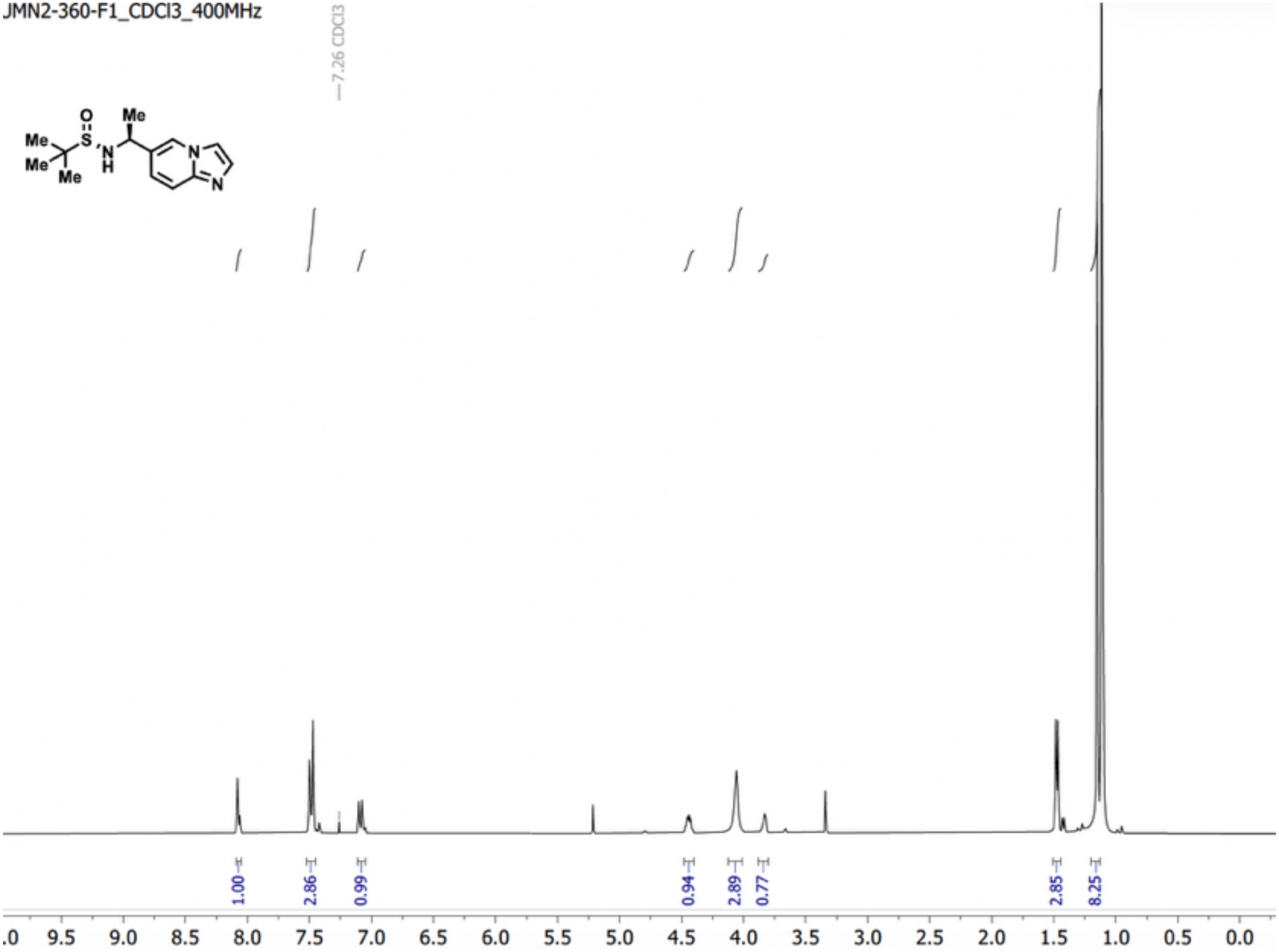

JMN2-360-F1_CDCl3_400MHz
7.26 CDCl3
O
Me
Me
S
N
H
Me
Me
N
N
1.00
2.86
0.99
0.94
2.89
0.77
2.85
8.25
.0 9.5 9.0 8.5 8.0 7.5 7.0 6.5 6.0 5.5 5.0 4.5 4.0 3.5 3.0 2.5 2.0 1.5 1.0 0.5 0.0

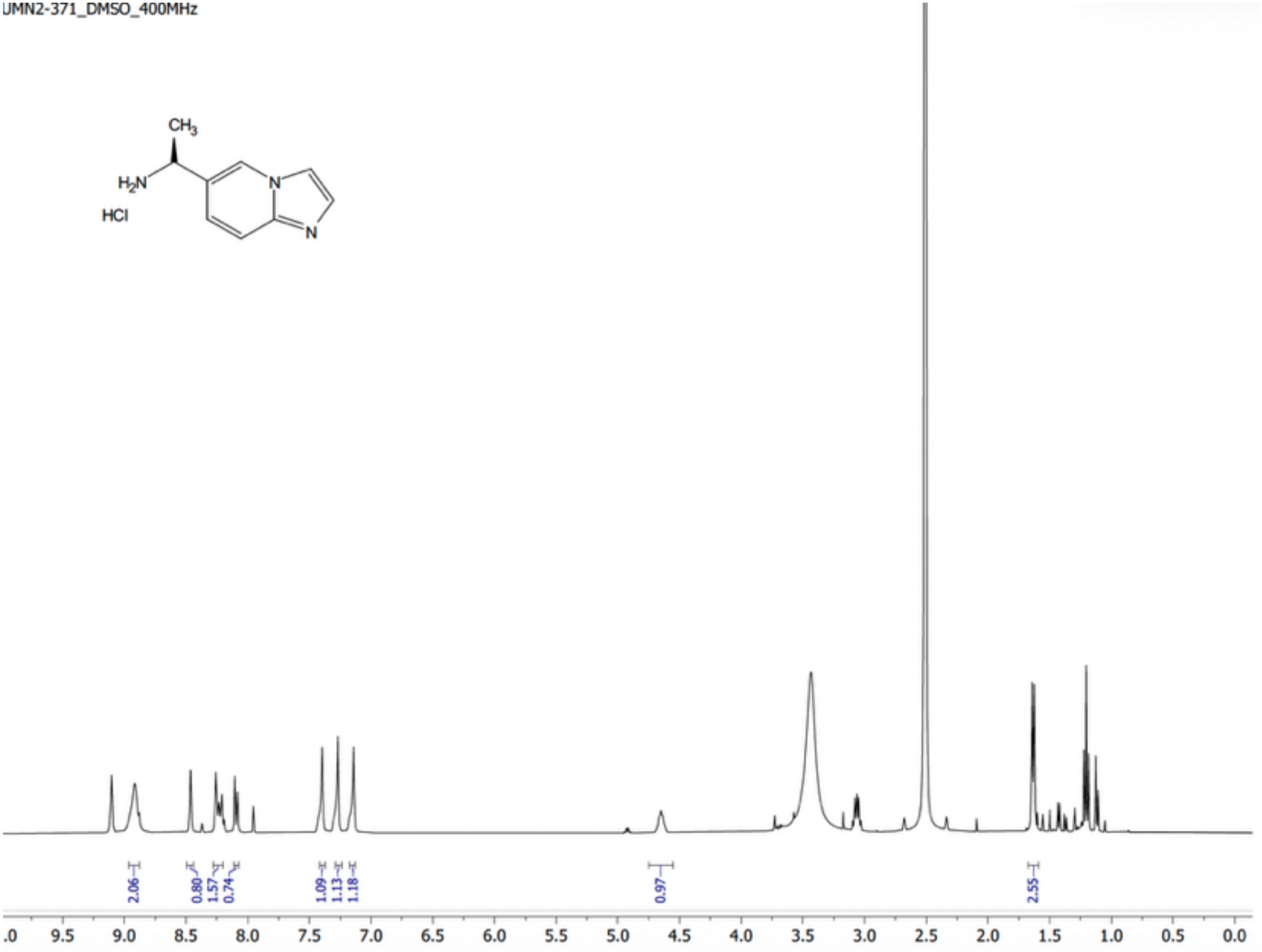

UMN2-371_DMSO_400MHz
$CH_3$
$H_2N$
HCl
N
N
2.06
0.80
1.57
0.74
1.09
1.13
1.18
0.97
2.55
.0 9.5 9.0 8.5 8.0 7.5 7.0 6.5 6.0 5.5 5.0 4.5 4.0 3.5 3.0 2.5 2.0 1.5 1.0 0.5 0.0

SPC-UMN-159_400MHz_DMSO

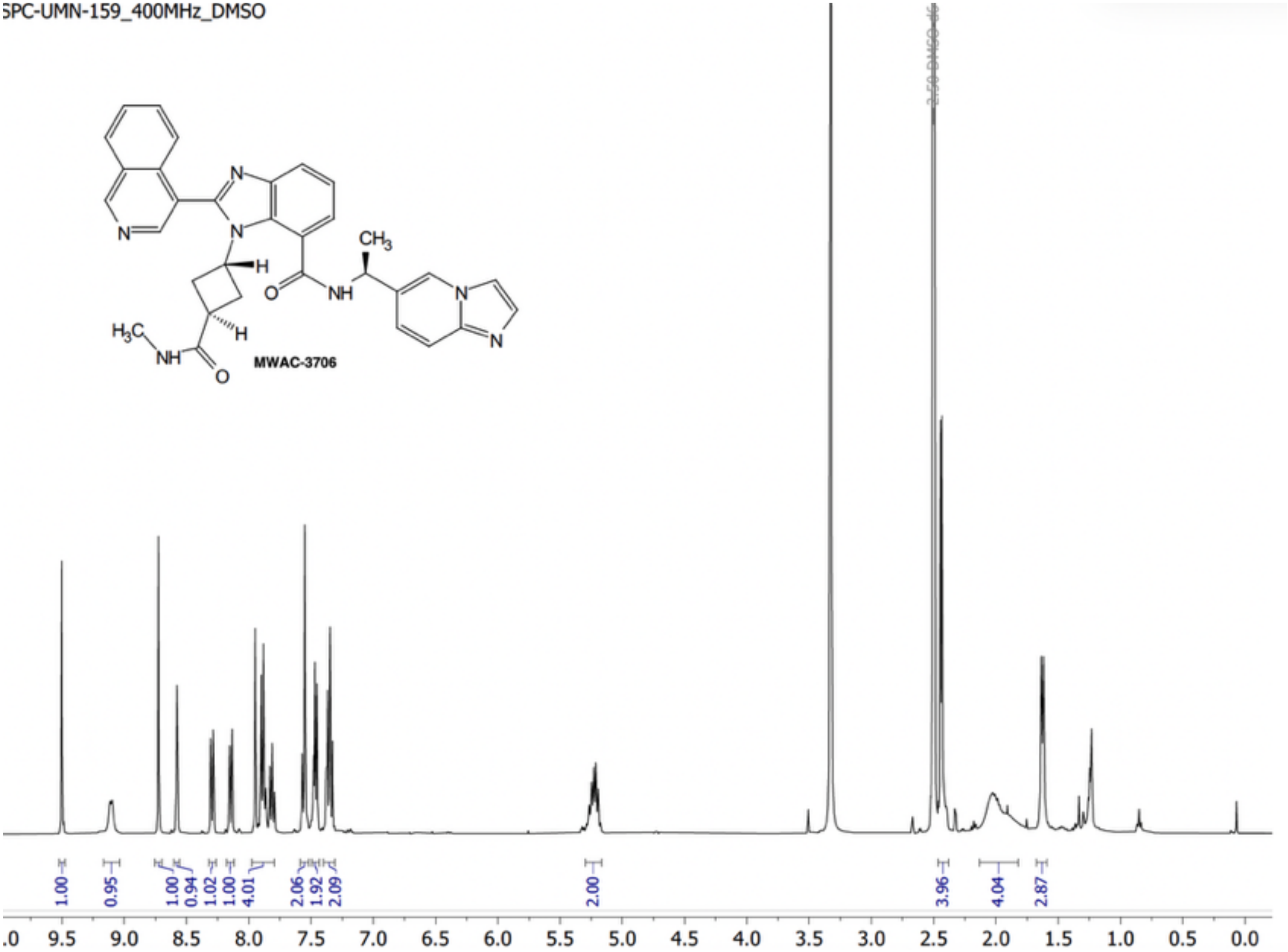

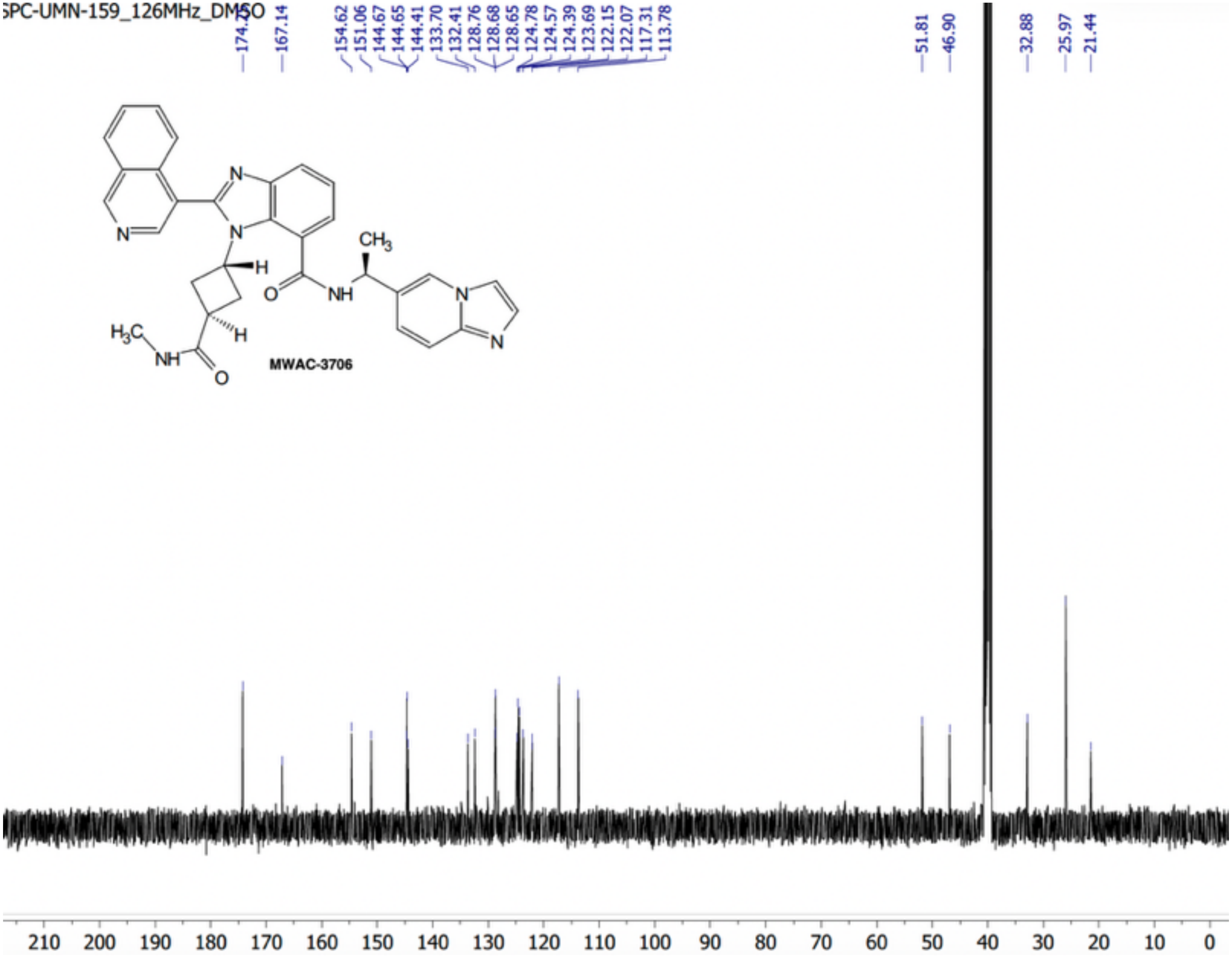

SPC-UMN-159_126MHz_DMSO
174.25
167.14
154.62
151.06
144.67
144.65
144.41
133.70
132.41
128.76
128.68
128.65
124.78
124.57
124.39
123.69
122.15
122.07
117.31
113.78
51.81
46.90
32.88
25.97
21.44
N
N
N
$CH_3$
H
O
NH
N
N
H
$H_3C$
NH
O
MWAC-3706
210 200 190 180 170 160 150 140 130 120 110 100 90 80 70 60 50 40 30 20 10 0

SPC-UMN-161
DMSO-400MHz

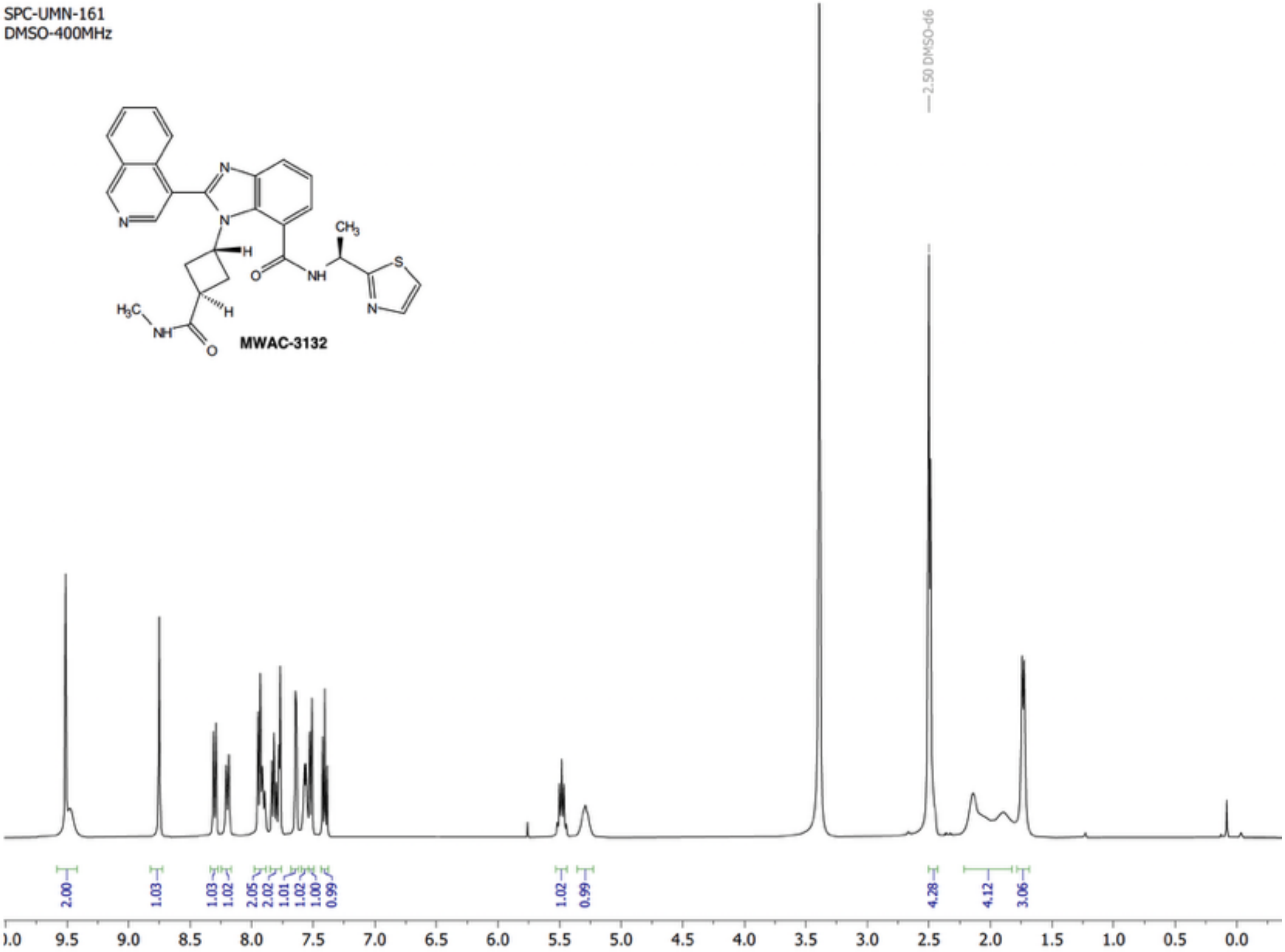

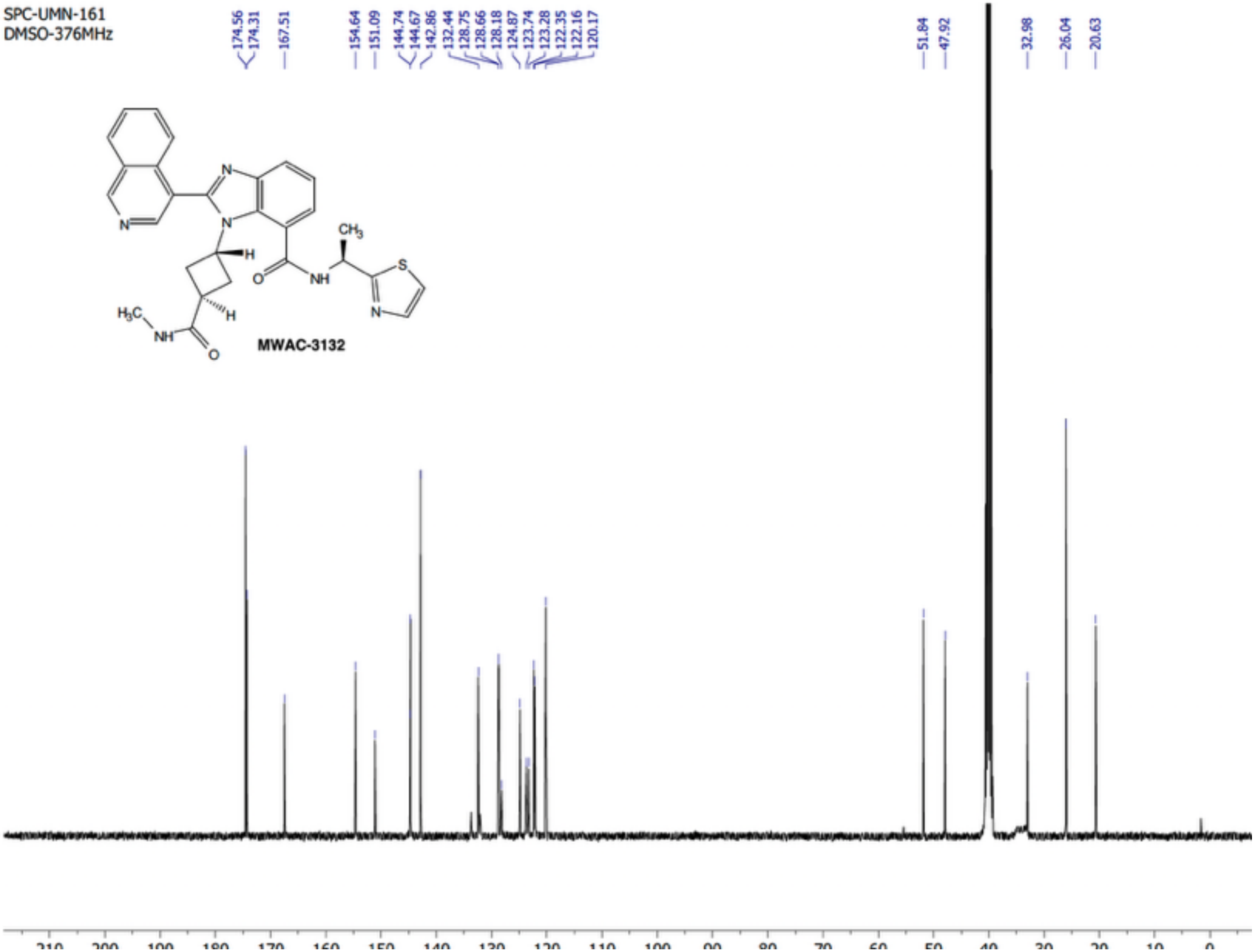

SPC-UMN-161
DMSO-376MHz
174.56
174.31
167.51
154.64
151.09
144.74
144.67
142.86
132.44
128.75
128.66
128.18
124.87
123.74
123.28
122.35
122.16
120.17
51.84
47.92
32.98
26.04
20.63
N
N
N
H
H
O
NH
$CH_3$
S
N
$H_3C$
NH
O
MWAC-3132

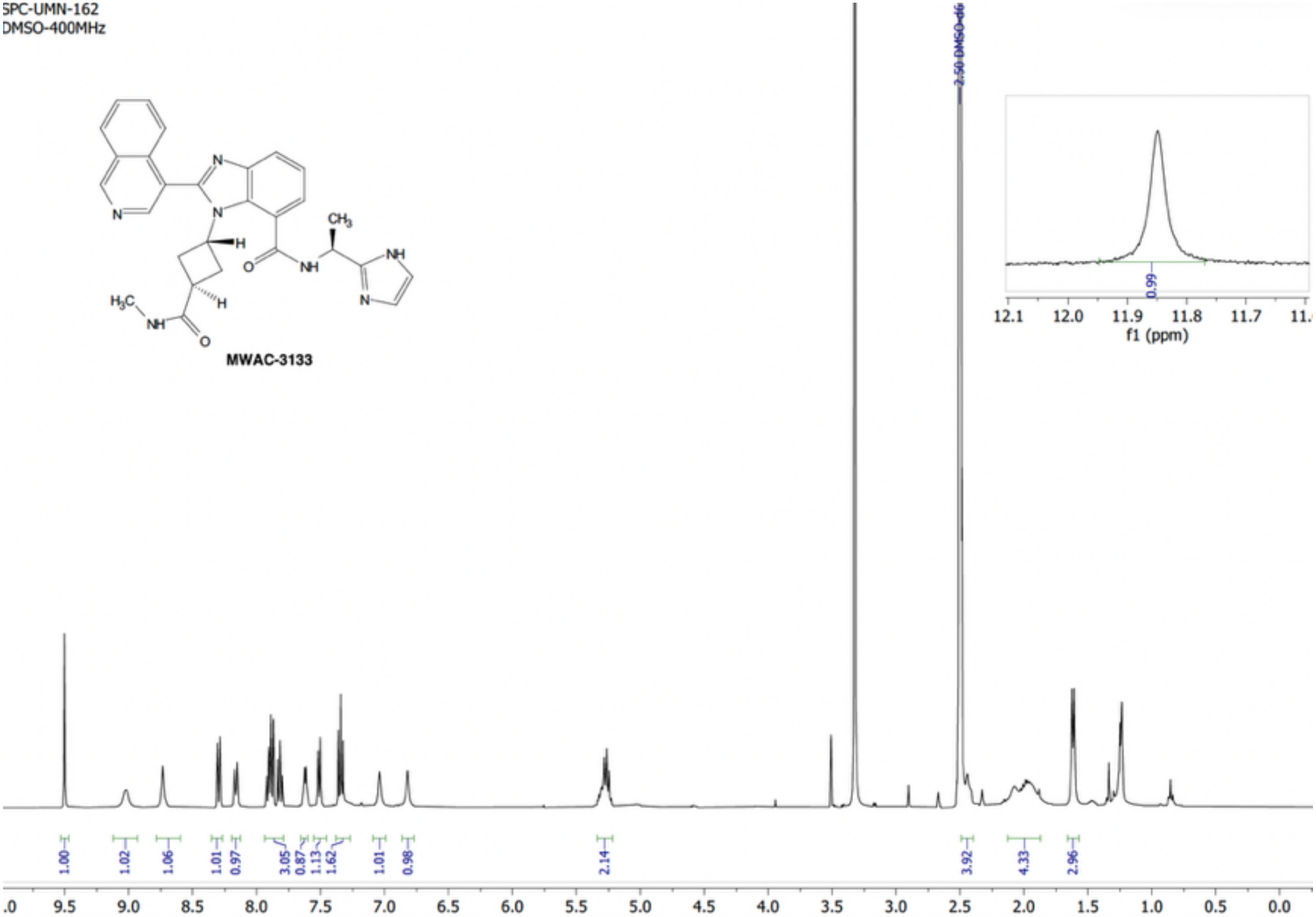

SPC-UMN-162
DMSO-400MHz
N
N
N
H
H
O
NH
CH3
NH
N
H3C
NH
O
MWAC-3133
2.50 DMSO-d6
0.99
12.1 12.0 11.9 11.8 11.7 11.
f1 (ppm)
1.00
1.02
1.06
1.01
0.97
3.05
0.87
1.13
1.62
1.01
0.98
2.14
3.92
4.33
2.96
.0 9.5 9.0 8.5 8.0 7.5 7.0 6.5 6.0 5.5 5.0 4.5 4.0 3.5 3.0 2.5 2.0 1.5 1.0 0.5 0.0

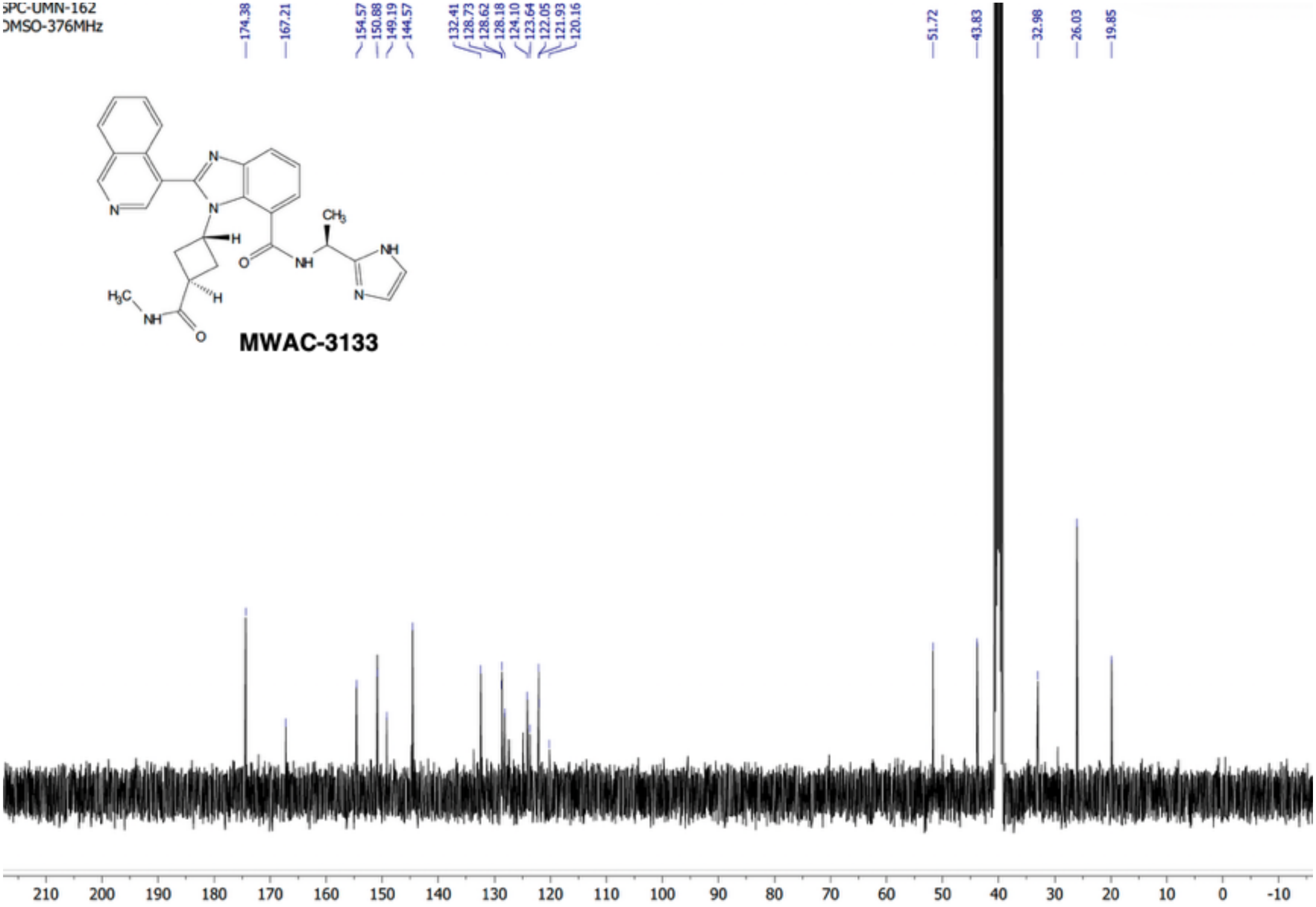

SPC-UMN-162
DMSO-376MHz
174.38
167.21
154.57
150.88
149.19
144.57
132.41
128.73
128.62
128.18
124.10
123.64
122.05
121.93
120.16
51.72
43.83
32.98
26.03
19.85
N
N
N
H
H
O
NH
$CH_3$
NH
N
$H_3C$
NH
O
MWAC-3133
210 200 190 180 170 160 150 140 130 120 110 100 90 80 70 60 50 40 30 20 10 0 -10

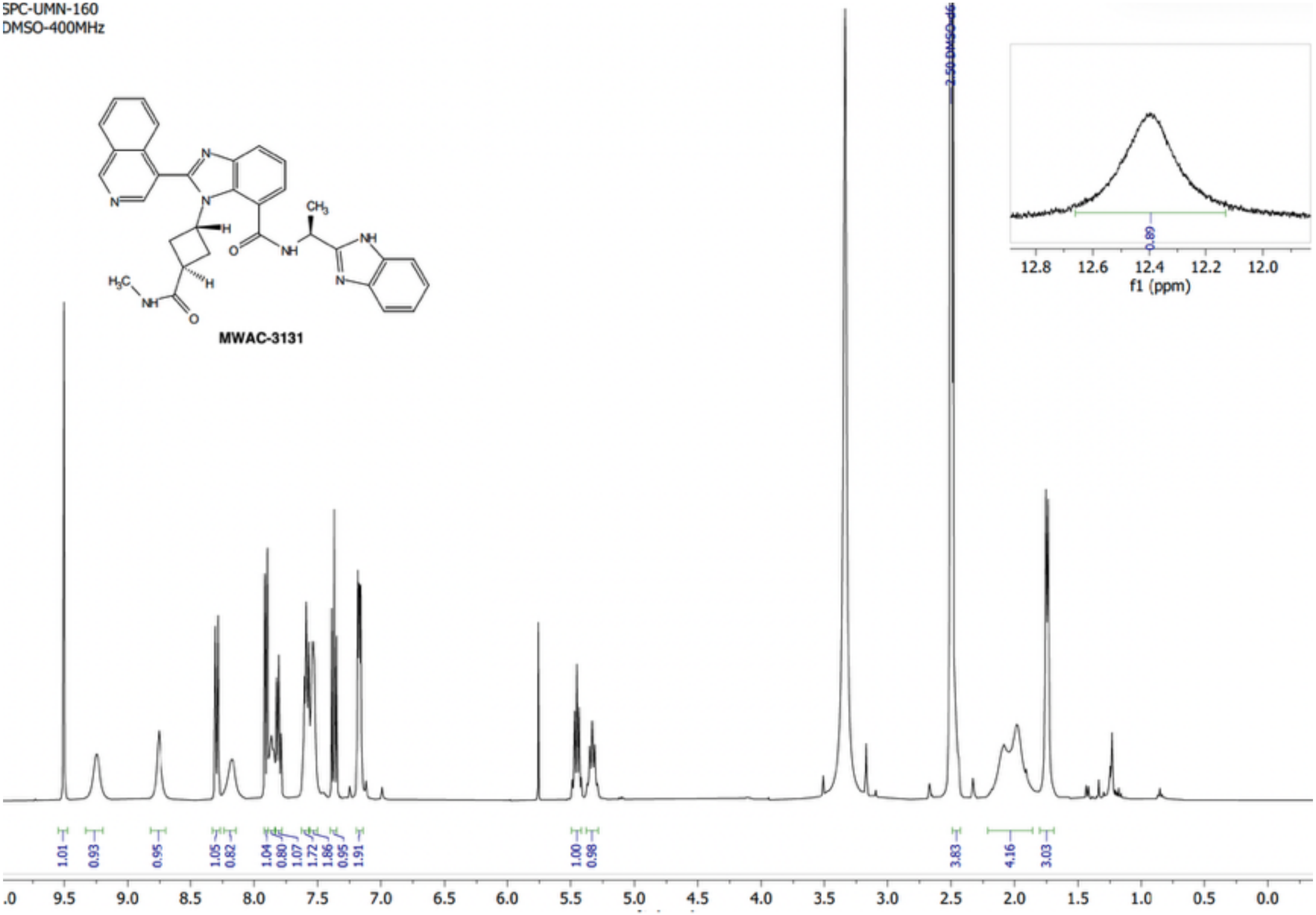

SPC-UMN-160
DMSO-400MHz
N
N
N
H
H
O
NH
$CH_3$
NH
N
$H_3C$
NH
O
MWAC-3131
2.50 DMSO-d6
0.89
12.8 12.6 12.4 12.2 12.0
f1 (ppm)
1.01 0.93 0.95 1.05 0.82 1.04 0.80 1.07 1.72 1.86 0.95 1.91 1.00 0.98 3.83 4.16 3.03
.0 9.5 9.0 8.5 8.0 7.5 7.0 6.5 6.0 5.5 5.0 4.5 4.0 3.5 3.0 2.5 2.0 1.5 1.0 0.5 0.0

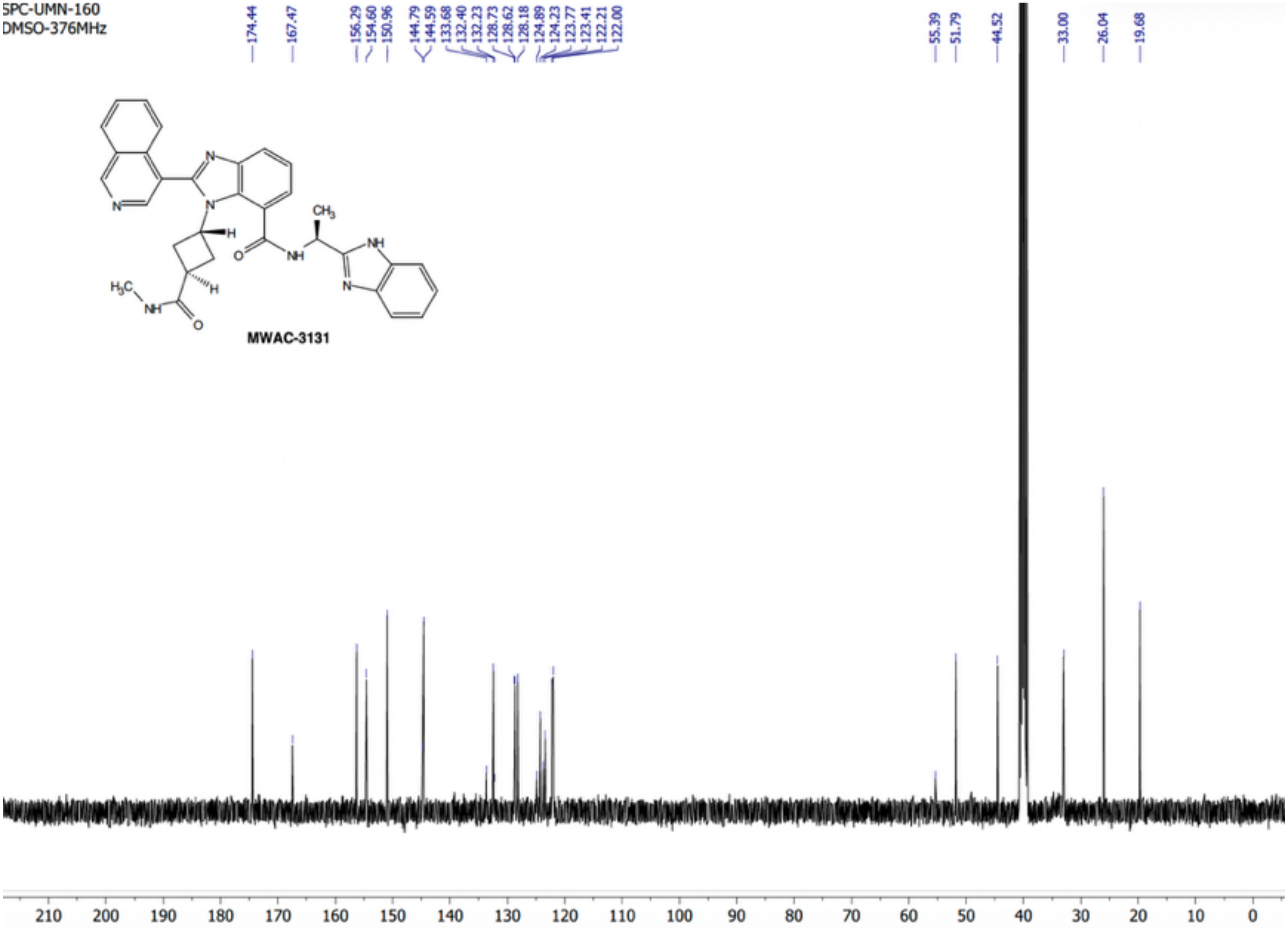

SPC-UMN-160
DMSO-376MHz
174.44
167.47
156.29
154.60
150.96
144.79
144.59
133.68
132.40
132.23
128.73
128.62
128.18
124.89
124.23
123.77
123.41
122.21
122.00
55.39
51.79
44.52
33.00
26.04
19.68
N
N
N
H
CH₃
O
NH
NH
N
H
H₃C
NH
O
MWAC-3131
210 200 190 180 170 160 150 140 130 120 110 100 90 80 70 60 50 40 30 20 10 0

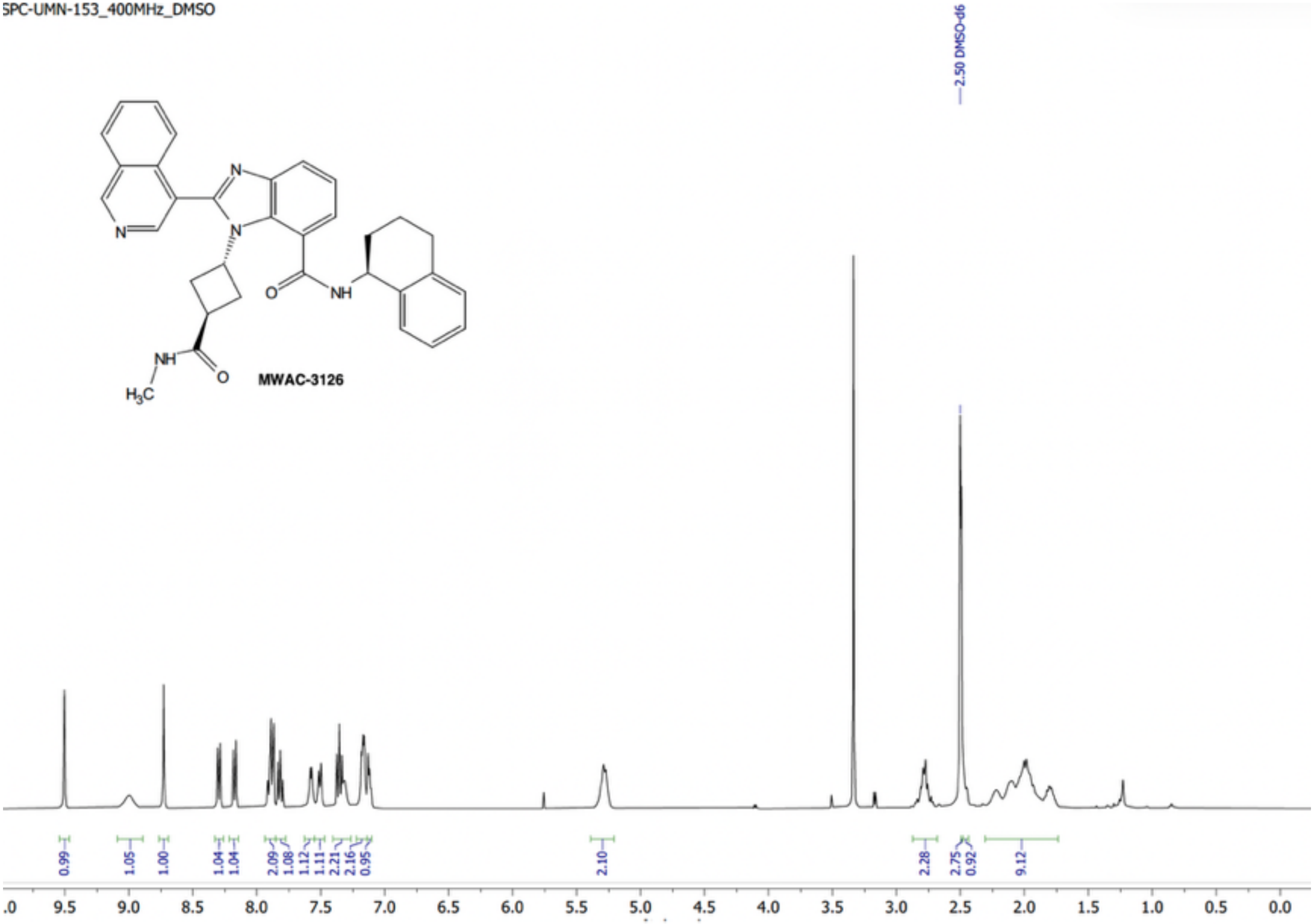

SPC-UMN-153_400MHz_DMSO
2.50 DMSO-d6
N
N
N
O
NH
NH
O
$H_3C$
MWAC-3126
0.99
1.05
1.00
1.04
1.04
2.09
1.08
1.12
1.11
2.21
2.16
0.95
2.10
2.28
2.75
0.92
9.12
.0 9.5 9.0 8.5 8.0 7.5 7.0 6.5 6.0 5.5 5.0 4.5 4.0 3.5 3.0 2.5 2.0 1.5 1.0 0.5 0.0

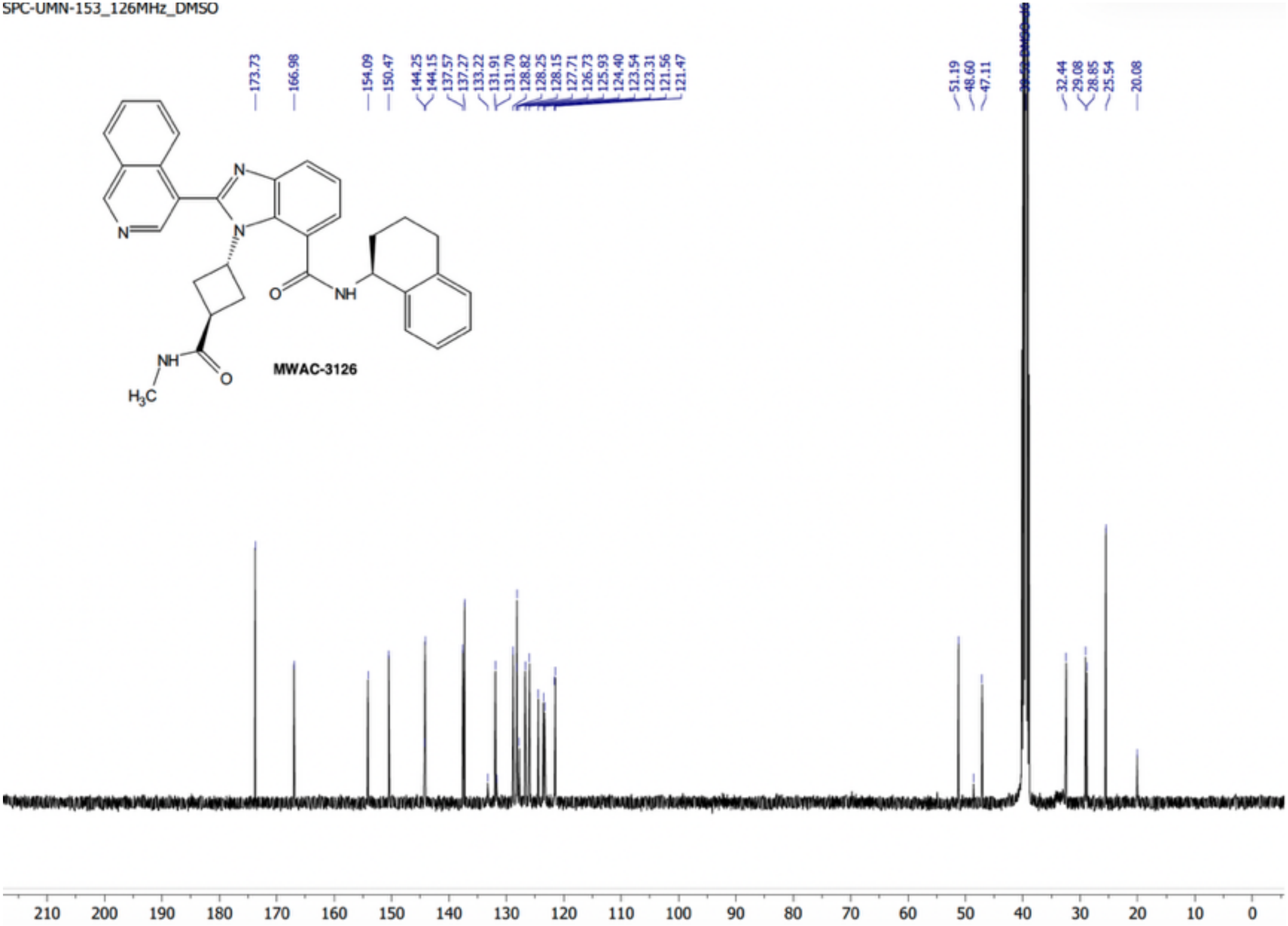

SPC-UMN-153_126MHz_DMSO
173.73
166.98
154.09
150.47
144.25
144.15
137.57
137.27
133.22
131.91
131.70
128.82
128.25
128.15
127.71
126.73
125.93
124.40
123.54
123.31
121.56
121.47
51.19
48.60
47.11
39.52 DMSO-d6
32.44
29.08
28.85
25.54
20.08
N
N
N
O
NH
NH
O
$H_3C$
MWAC-3126
210 200 190 180 170 160 150 140 130 120 110 100 90 80 70 60 50 40 30 20 10 0

SPC-UMN-154_400MHz_DMSO

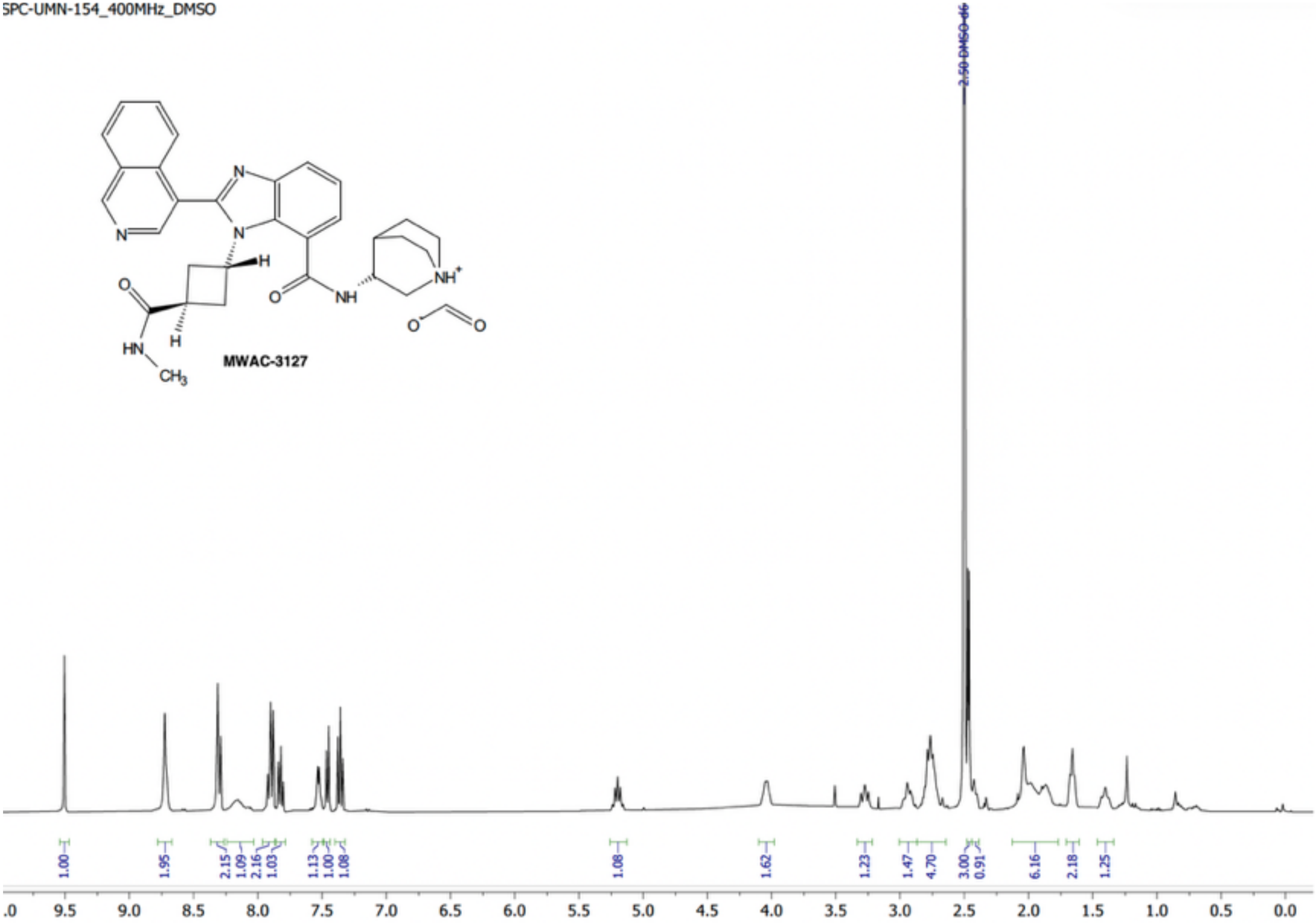

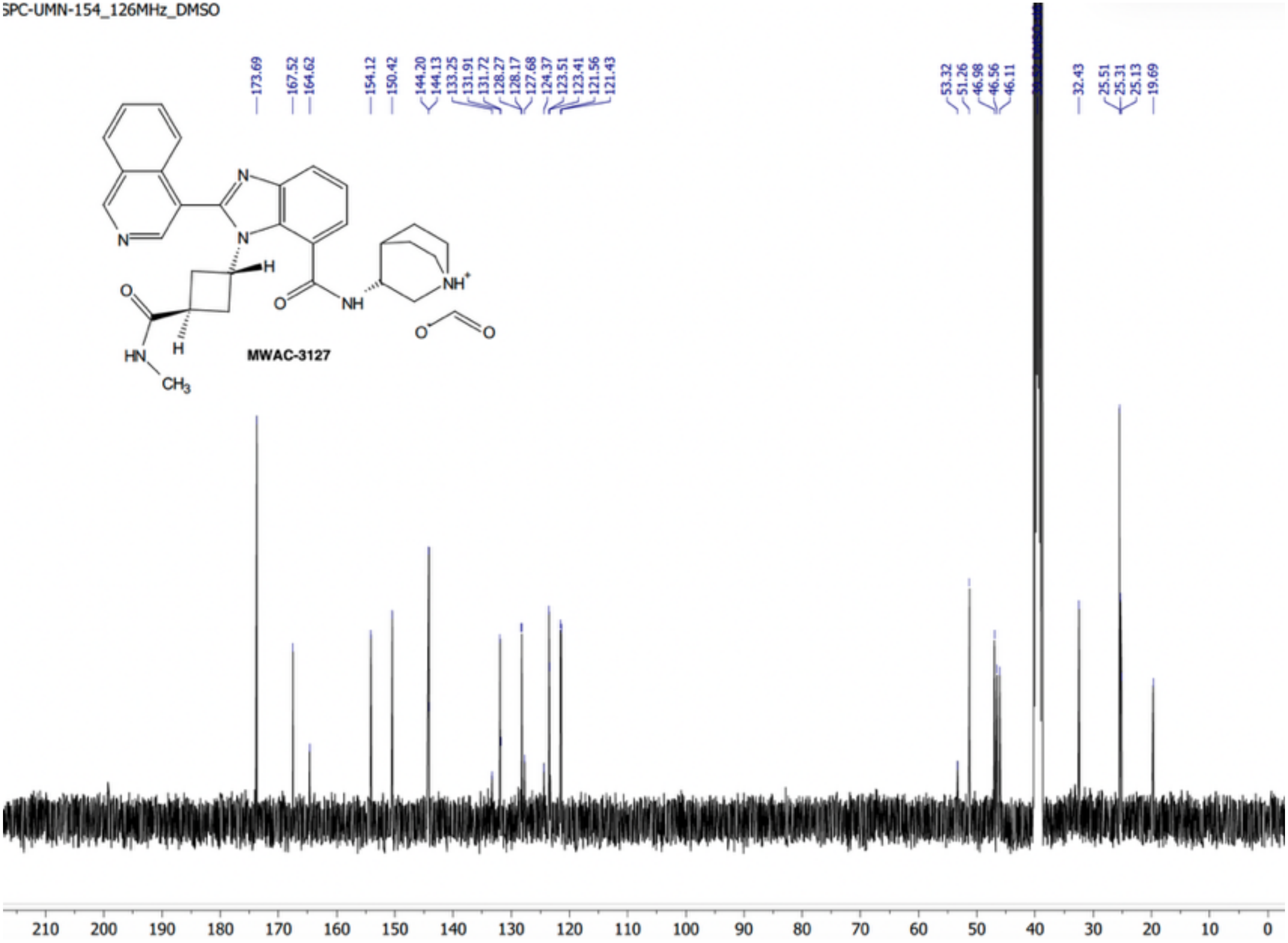

SPC-UMN-154_126MHz_DMSO
173.69
167.52
164.62
154.12
150.42
144.20
144.13
133.25
131.91
131.72
128.27
128.17
127.68
124.37
123.51
123.41
121.56
121.43
53.32
51.26
46.98
46.56
46.11
39.52 DMSO-d6
32.43
25.51
25.31
25.13
19.69
N
N
N
H
O
NH
$NH^+$
O
HN
H
$CH_3$
$O^-$
O
MWAC-3127
210 200 190 180 170 160 150 140 130 120 110 100 90 80 70 60 50 40 30 20 10 0

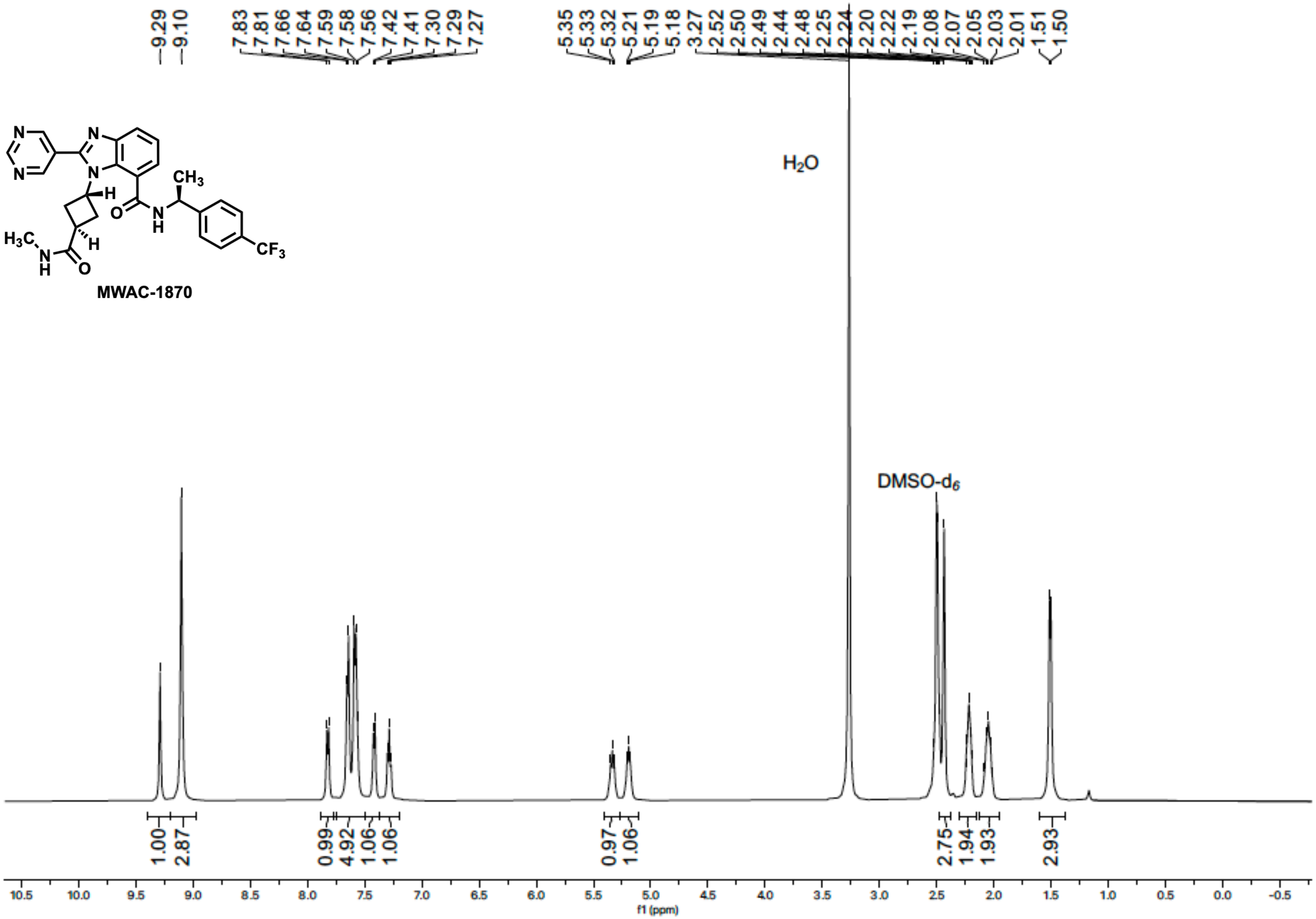

9.29 9.10
7.83 7.81 7.66 7.64 7.59 7.58 7.56 7.42 7.41 7.30 7.29 7.27
5.35 5.33 5.32 5.21 5.19 5.18 3.27 2.52 2.50 2.49 2.44 2.48 2.25 2.24 2.20 2.22 2.19 2.08 2.07 2.05 2.03 2.01 1.51 1.50
N
N
N
N
H
O
N
H
$CH_3$
$CF_3$
H
$H_3C$
N
H
O
MWAC-1870
$H_2O$
DMSO-$d_6$
1.00 2.87
0.99 4.92 1.06 1.06
0.97 1.06
2.75 1.94 1.93
2.93
10.5 10.0 9.5 9.0 8.5 8.0 7.5 7.0 6.5 6.0 5.5 5.0 4.5 4.0 3.5 3.0 2.5 2.0 1.5 1.0 0.5 0.0 -0.5
f1 (ppm)

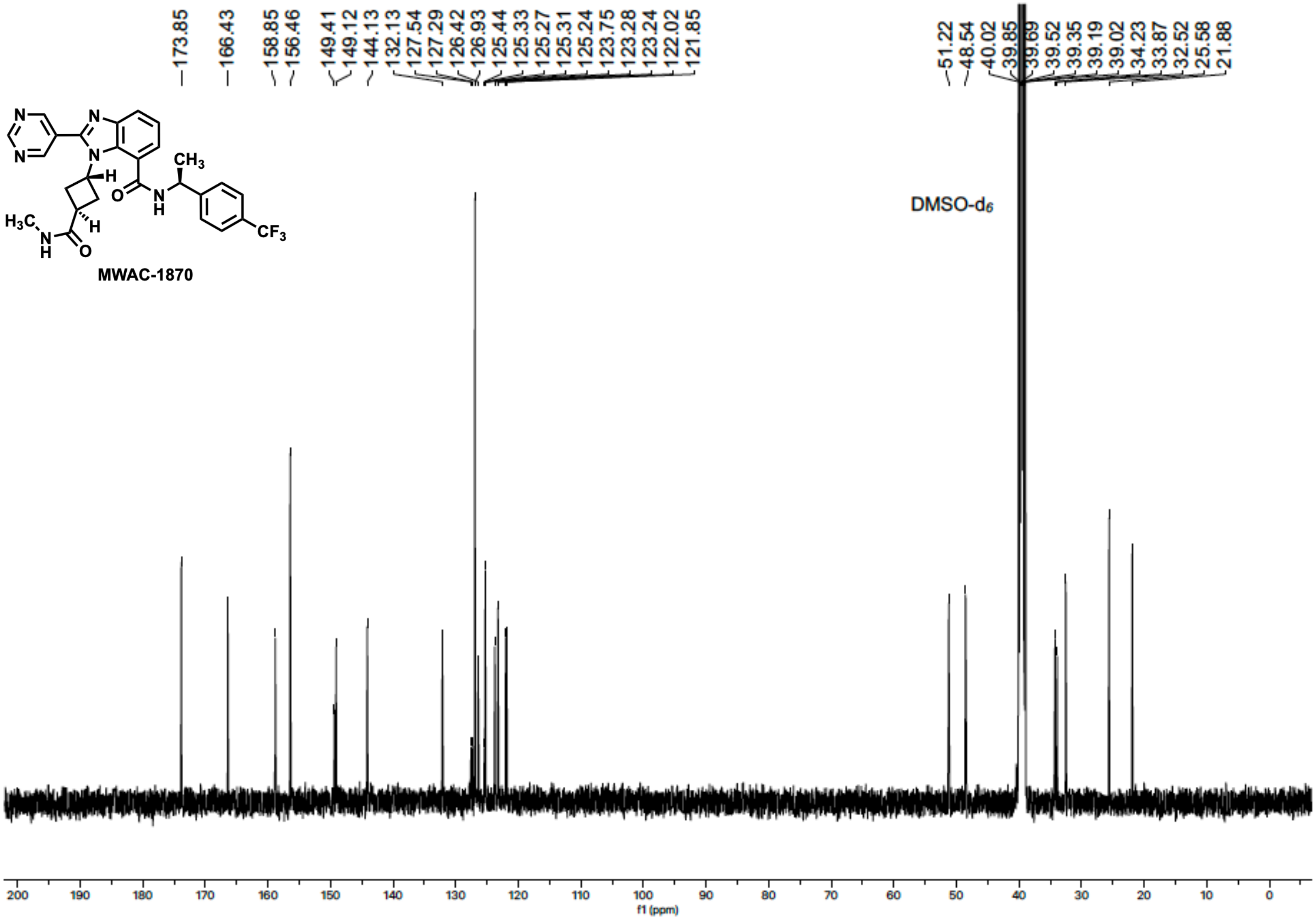

173.85
166.43
158.85
156.46
149.41
149.12
144.13
132.13
127.54
127.29
126.42
126.93
125.44
125.33
125.27
125.31
125.24
123.75
123.28
123.24
122.02
121.85
51.22
48.54
40.02
39.85
39.69
39.52
39.35
39.19
39.02
34.23
33.87
32.52
25.58
21.88
N
N
N
N
H
$CH_3$
O
N
H
$CF_3$
H
$H_3C$
N
H
O
MWAC-1870
DMSO-$d_6$
200 190 180 170 160 150 140 130 120 110 100 90 80 70 60 50 40 30 20 10 0
f1 (ppm)

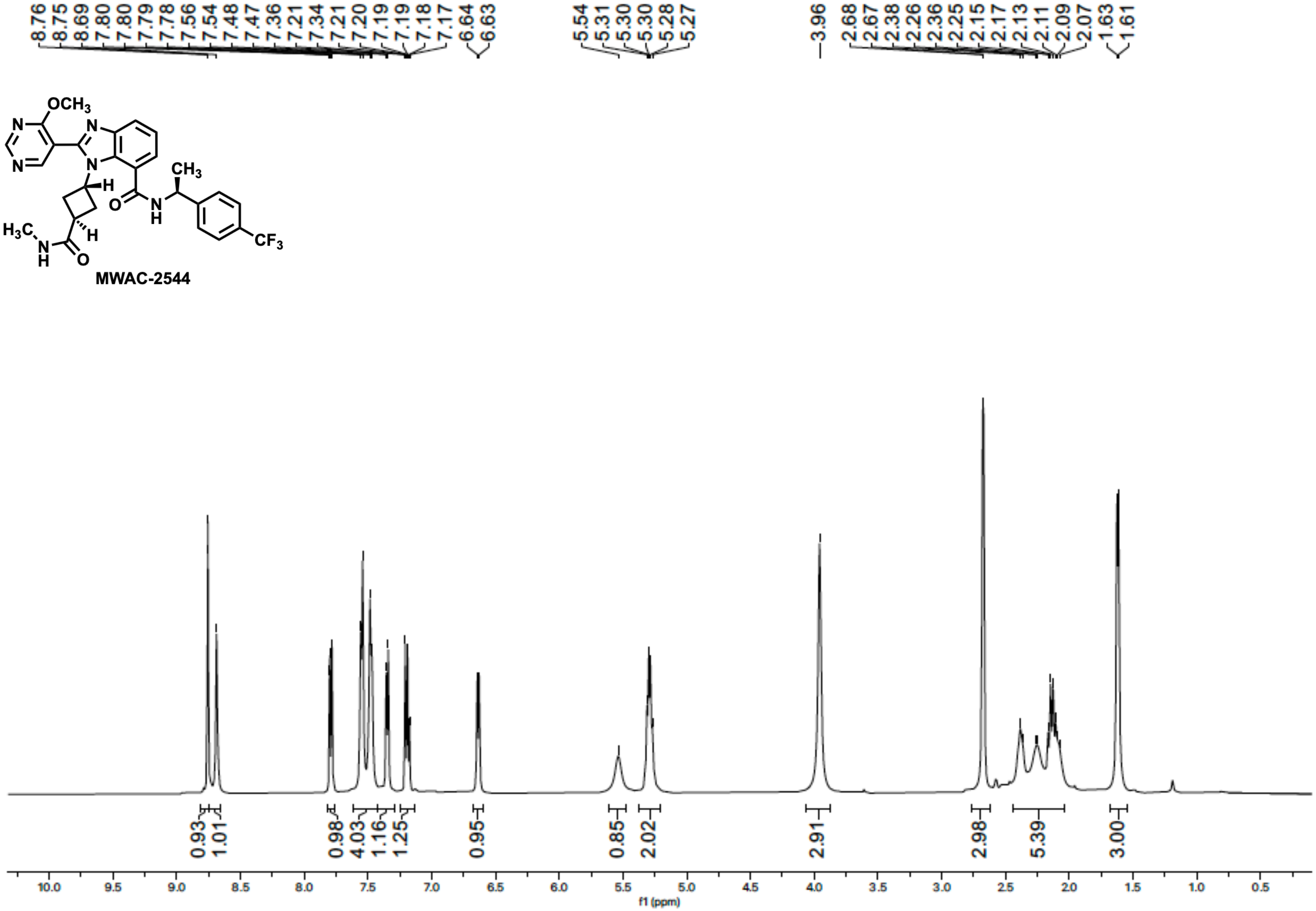

8.76
8.75
8.69
7.80
7.80
7.79
7.78
7.56
7.54
7.48
7.47
7.36
7.21
7.34
7.21
7.20
7.19
7.19
7.18
7.17
6.64
6.63
5.54
5.31
5.30
5.30
5.28
5.27
3.96
2.68
2.67
2.38
2.26
2.36
2.25
2.15
2.17
2.13
2.11
2.09
2.07
1.63
1.61
$OCH_3$
N
N
N
N
H
$CH_3$
O
N
H
$CF_3$
H
$H_3C$
N
H
O
MWAC-2544
0.93
1.01
0.98
4.03
1.16
1.25
0.95
0.85
2.02
2.91
2.98
5.39
3.00
10.0
9.5
9.0
8.5
8.0
7.5
7.0
6.5
6.0
5.5
5.0
4.5
4.0
3.5
3.0
2.5
2.0
1.5
1.0
0.5
f1 (ppm)

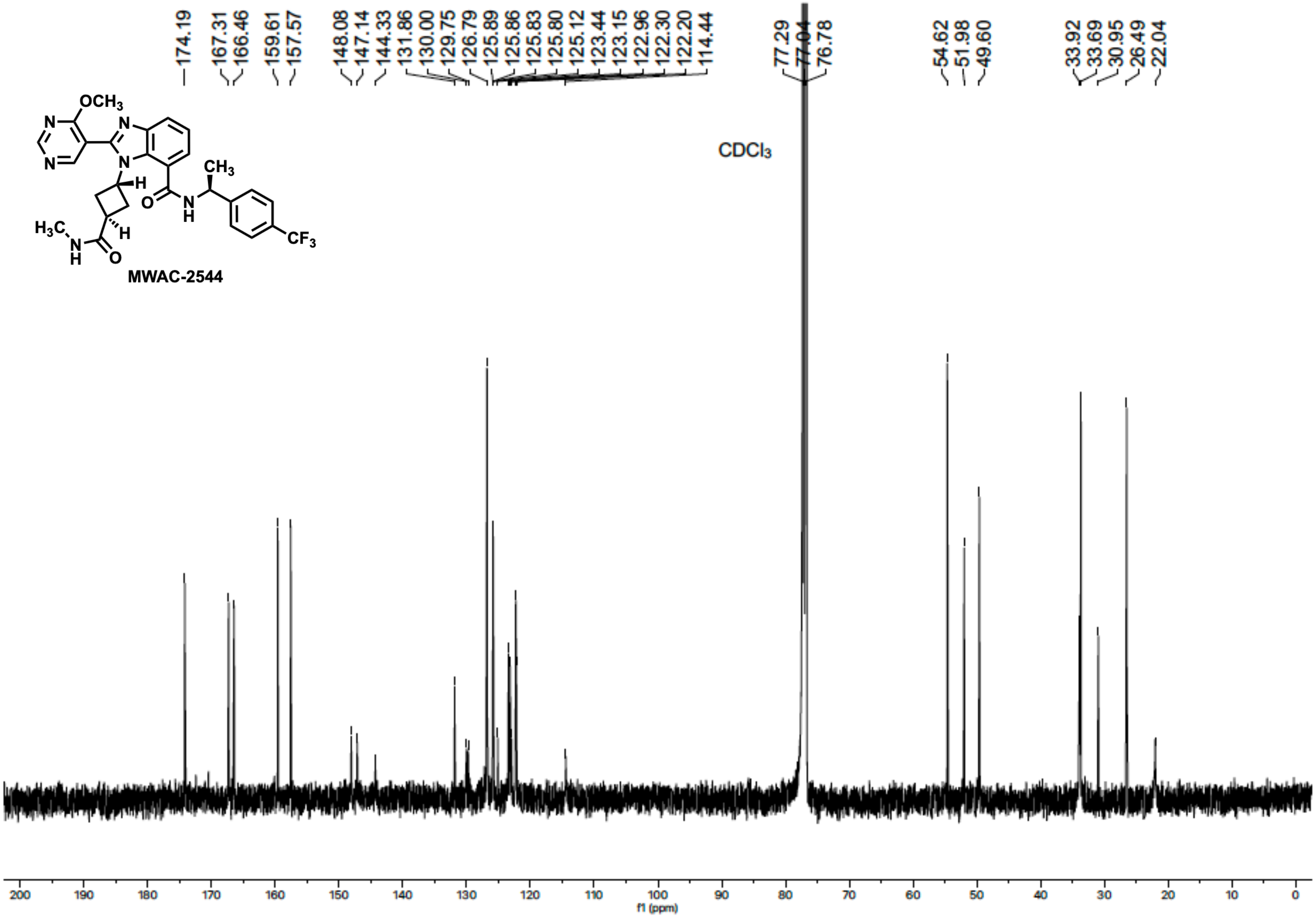

174.19
167.31
166.46
159.61
157.57
148.08
147.14
144.33
131.86
130.00
129.75
126.79
125.89
125.86
125.83
125.80
125.12
123.44
123.15
122.96
122.30
122.20
114.44
77.29
77.04
76.78
54.62
51.98
49.60
33.92
33.69
30.95
26.49
22.04
$CDCl_3$
$OCH_3$
N
N
N
N
H
$CH_3$
O
N
H
$CF_3$
$H_3C$
N
H
O
H
MWAC-2544
200 190 180 170 160 150 140 130 120 110 100 90 80 70 60 50 40 30 20 10 0
f1 (ppm)

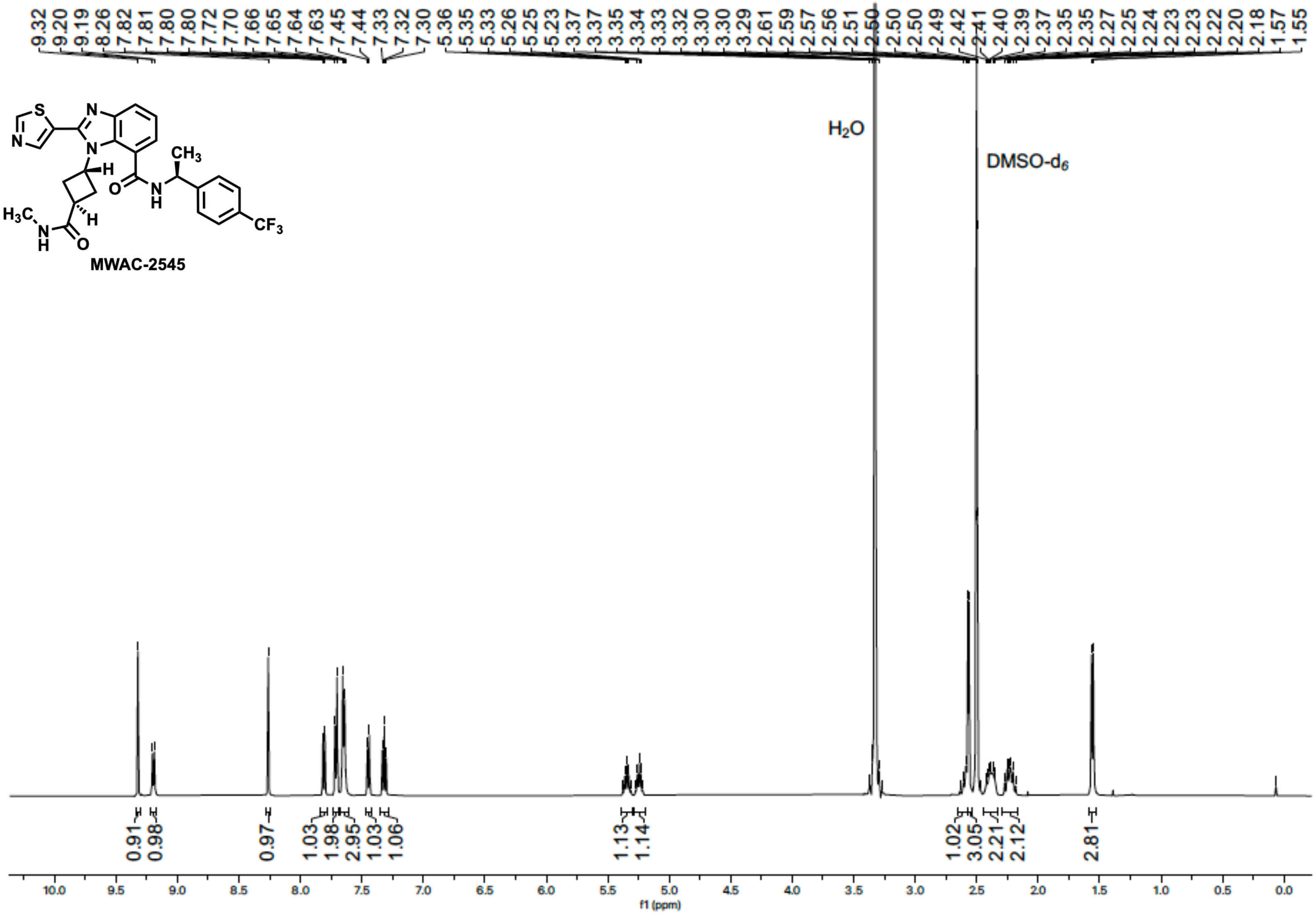

9.32 9.20 9.19 8.26 7.82 7.81 7.80 7.80 7.72 7.70 7.66 7.65 7.64 7.63 7.45 7.44 7.33 7.32 7.30 5.36 5.35 5.33 5.26 5.25 5.23 3.37 3.37 3.35 3.34 3.33 3.32 3.30 3.30 3.29 2.61 2.59 2.57 2.56 2.51 2.50 2.50 2.50 2.49 2.42 2.41 2.40 2.39 2.37 2.35 2.35 2.27 2.25 2.24 2.23 2.23 2.22 2.20 2.18 1.57 1.55
S
N
N
N
H
$CH_3$
O
N
H
$CF_3$
H
$H_3C$
N
H
O
MWAC-2545
$H_2O$
DMSO-$d_6$
0.91 0.98 0.97 1.03 1.98 2.95 1.03 1.06 1.13 1.14 1.02 3.05 2.21 2.12 2.81
10.0 9.5 9.0 8.5 8.0 7.5 7.0 6.5 6.0 5.5 5.0 4.5 4.0 3.5 3.0 2.5 2.0 1.5 1.0 0.5 0.0
f1 (ppm)

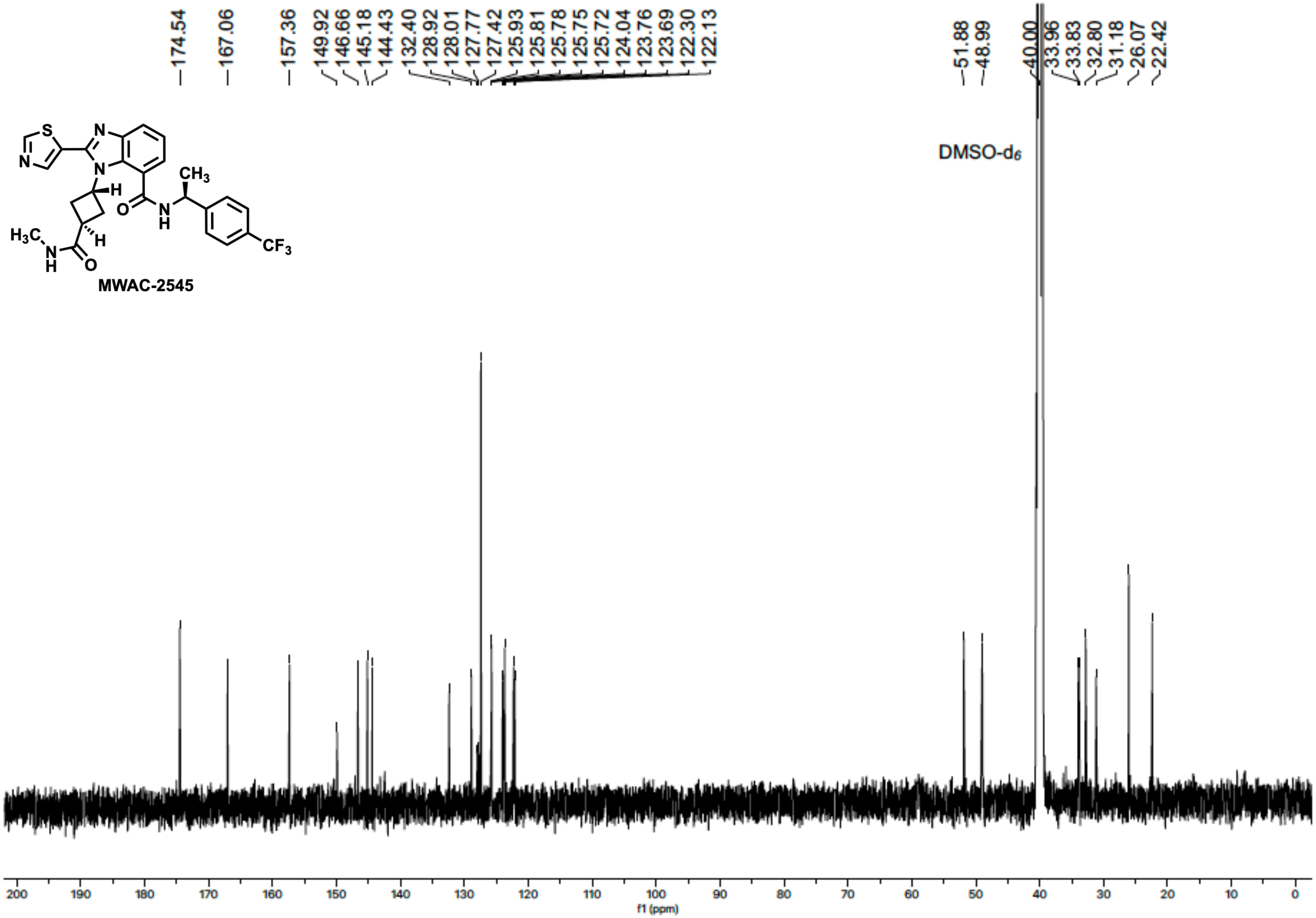

174.54
167.06
157.36
149.92
146.66
145.18
144.43
132.40
128.92
128.01
127.77
127.42
125.93
125.81
125.78
125.75
125.72
124.04
123.76
123.69
122.30
122.13
51.88
48.99
40.00
33.96
33.83
32.80
31.18
26.07
22.42
DMSO-$d_6$
S
N
N
N
H
$CH_3$
O
N
H
$CF_3$
H
$H_3C$
N
H
O
MWAC-2545
200 190 180 170 160 150 140 130 120 110 100 90 80 70 60 50 40 30 20 10 0
f1 (ppm)

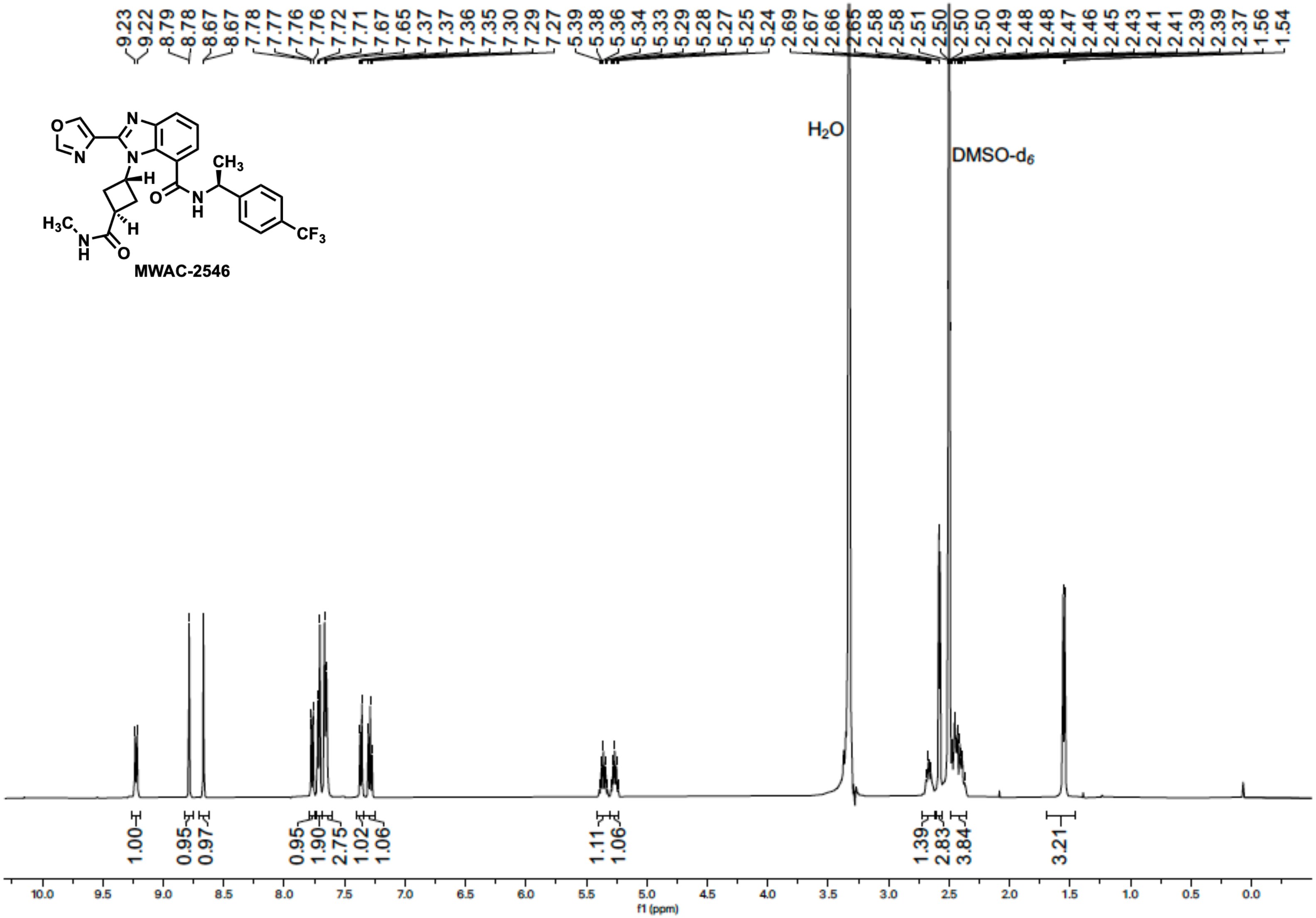

9.23 9.22 8.79 8.78 8.67 8.67 7.78 7.77 7.76 7.76 7.72 7.71 7.67 7.65 7.37 7.37 7.36 7.35 7.30 7.29 7.27 5.39 5.38 5.36 5.34 5.33 5.29 5.28 5.27 5.25 5.24 2.69 2.67 2.66 2.65 2.58 2.58 2.51 2.50 2.50 2.50 2.49 2.48 2.48 2.47 2.46 2.45 2.43 2.41 2.41 2.39 2.39 2.37 1.56 1.54
$H_2O$
DMSO-$d_6$
O N N N $CH_3$ H O N H $CF_3$ H $H_3C$ N H O
MWAC-2546
1.00 0.95 0.97 0.95 1.90 2.75 1.02 1.06 1.11 1.06 1.39 2.83 3.84 3.21
10.0 9.5 9.0 8.5 8.0 7.5 7.0 6.5 6.0 5.5 5.0 4.5 4.0 3.5 3.0 2.5 2.0 1.5 1.0 0.5 0.0
f1 (ppm)

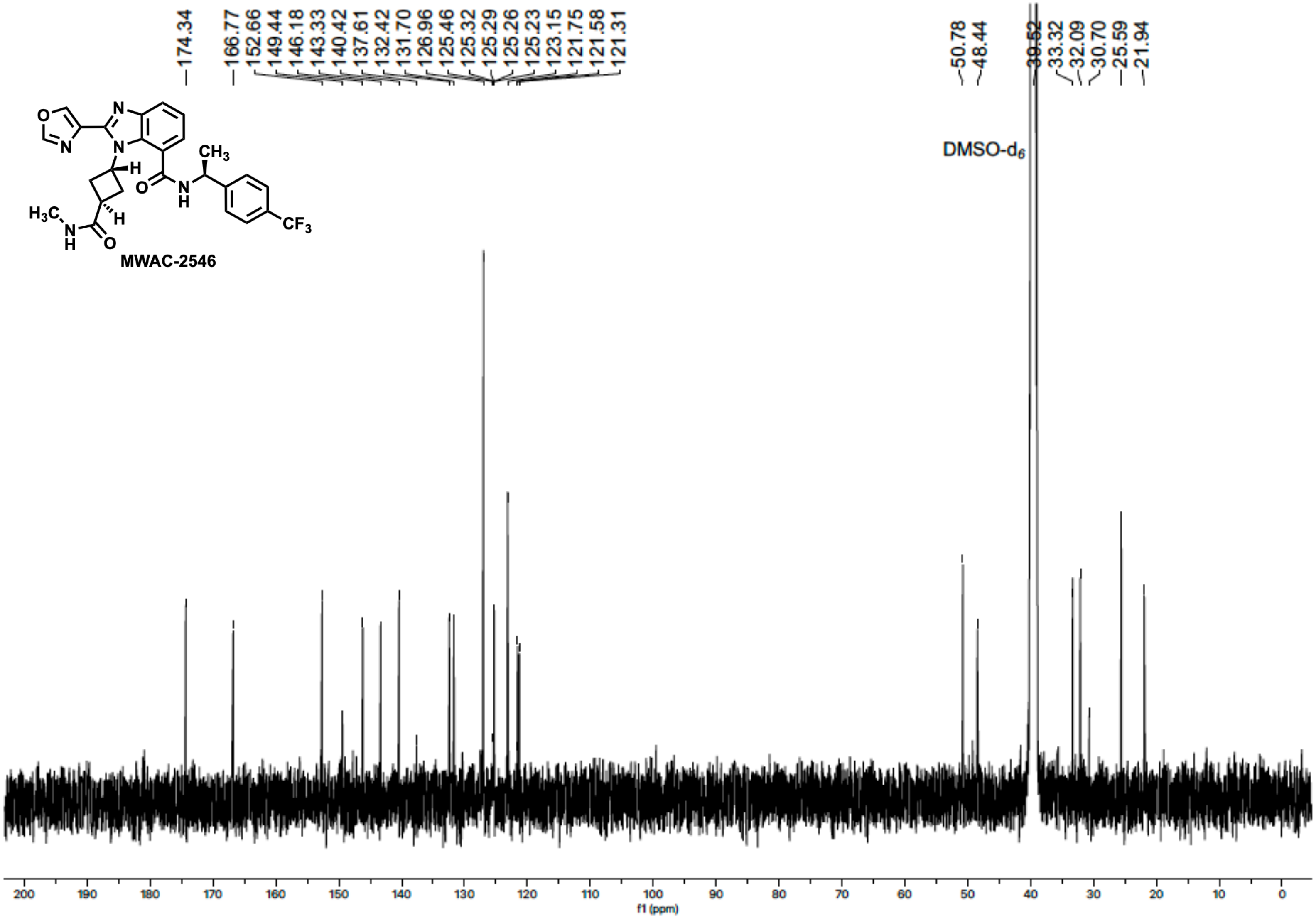

174.34
166.77
152.66
149.44
146.18
143.33
140.42
137.61
132.42
131.70
126.96
125.46
125.32
125.29
125.26
125.23
123.15
121.75
121.58
121.31
50.78
48.44
39.52
33.32
32.09
30.70
25.59
21.94
O
N
N
N
H
$CH_3$
O
N
H
$CF_3$
H
$H_3C$
N
H
O
DMSO-$d_6$
200 190 180 170 160 150 140 130 120 110 100 90 80 70 60 50 40 30 20 10 0
f1 (ppm)


**MWAC-2546**

SPC-UMN-167_DMSO_400MHz

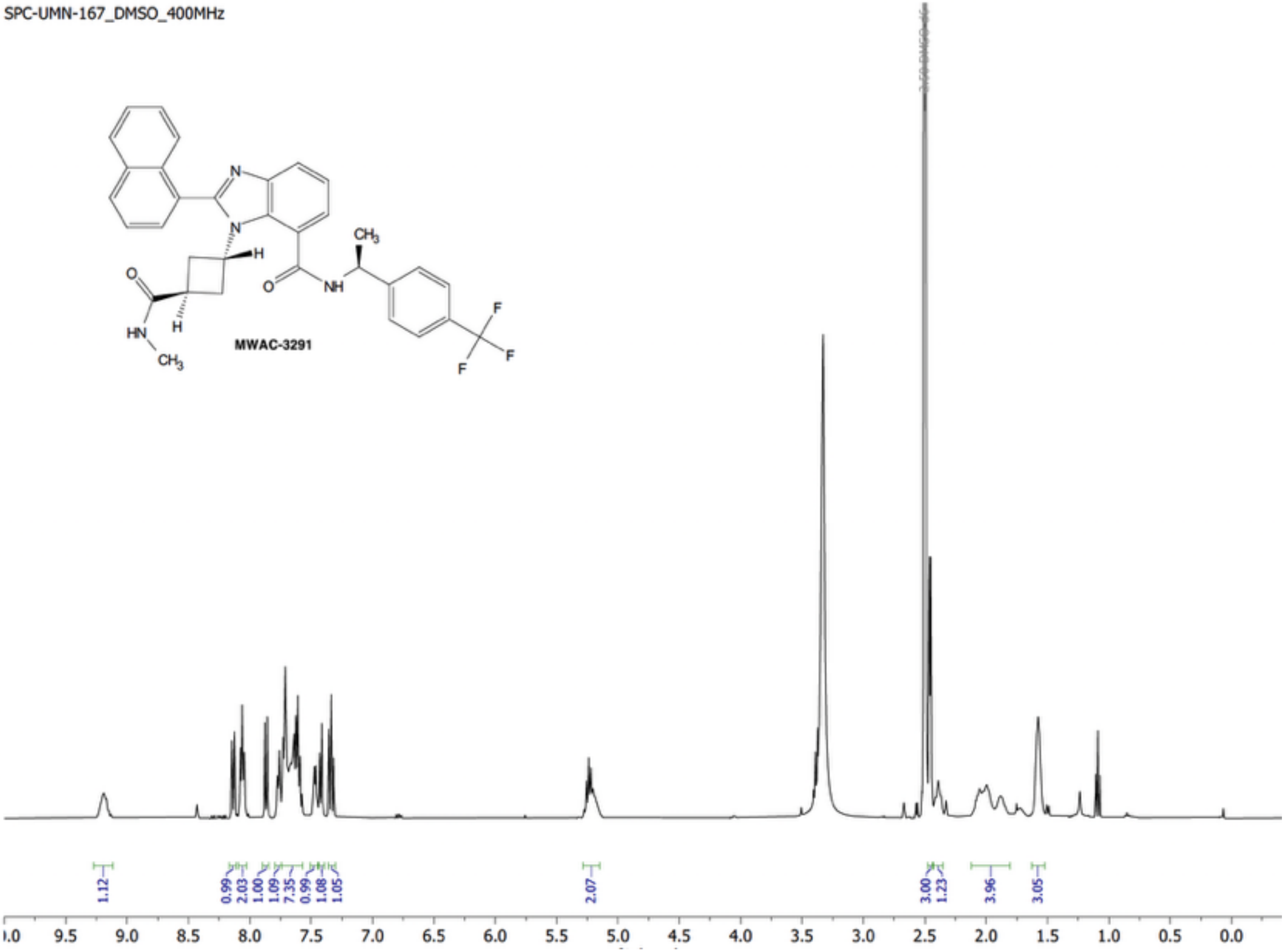

SPC-UMN-167_DMSO_126MHz

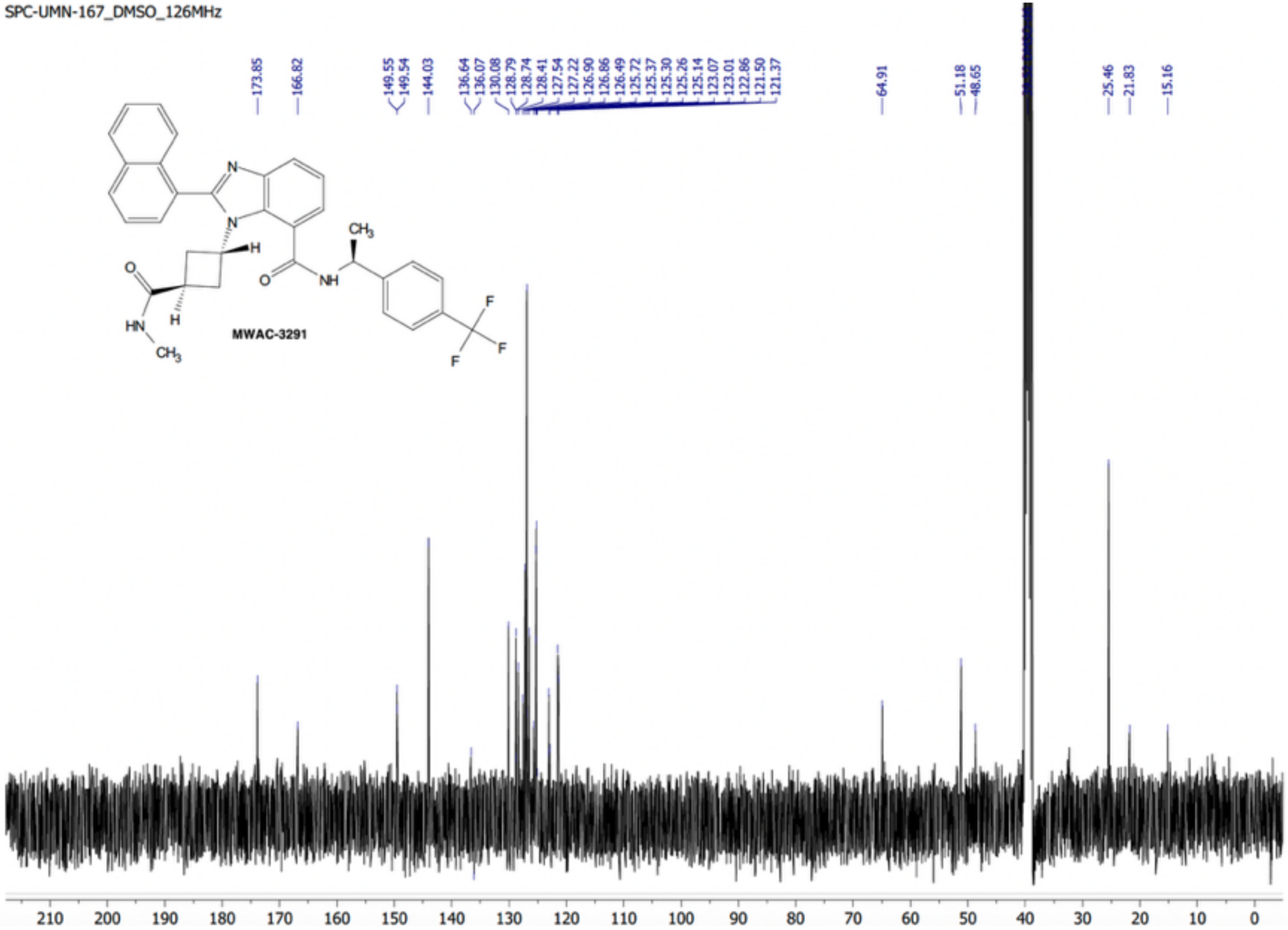

SPC-UMN-168_400MHz_DMSO

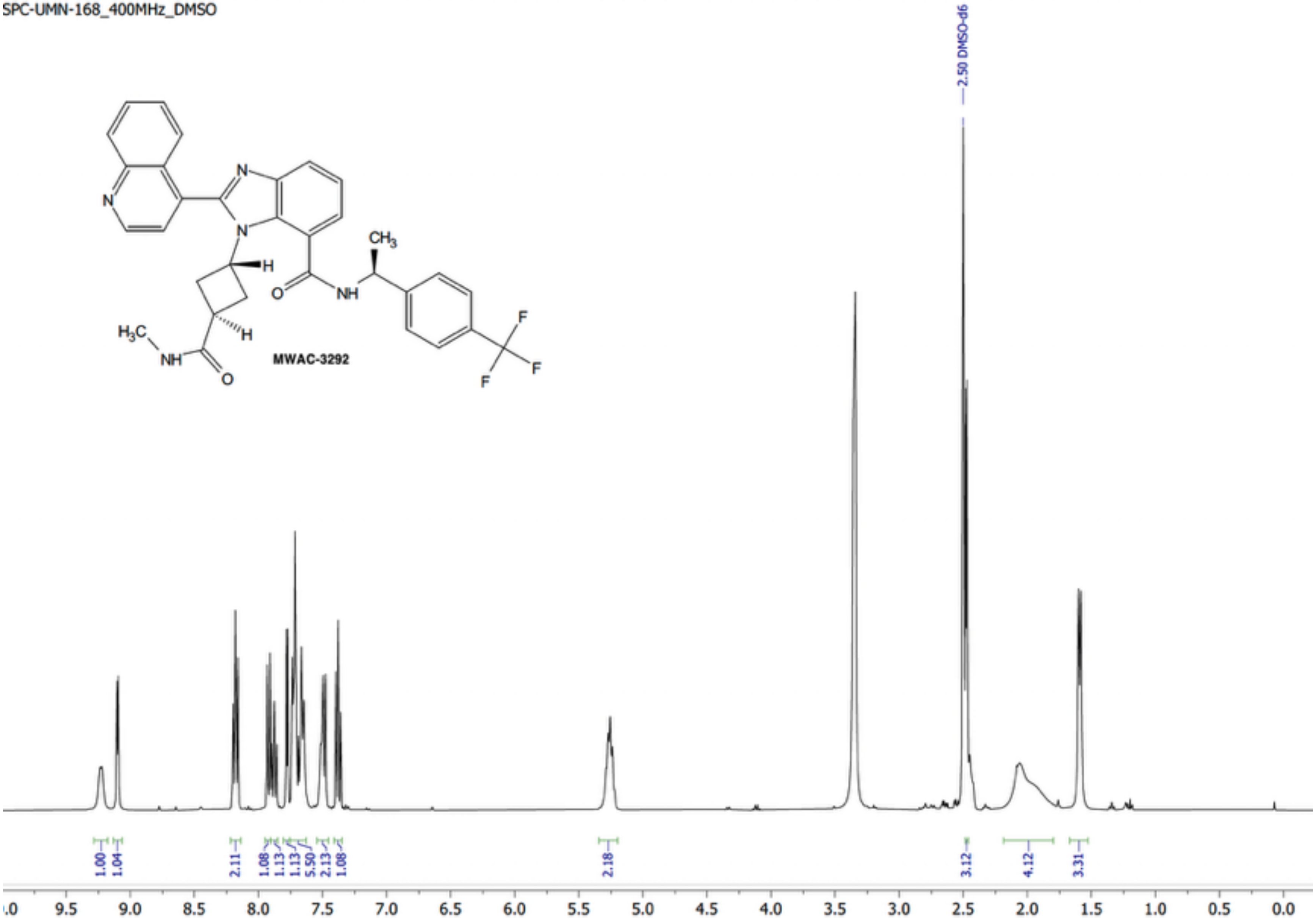

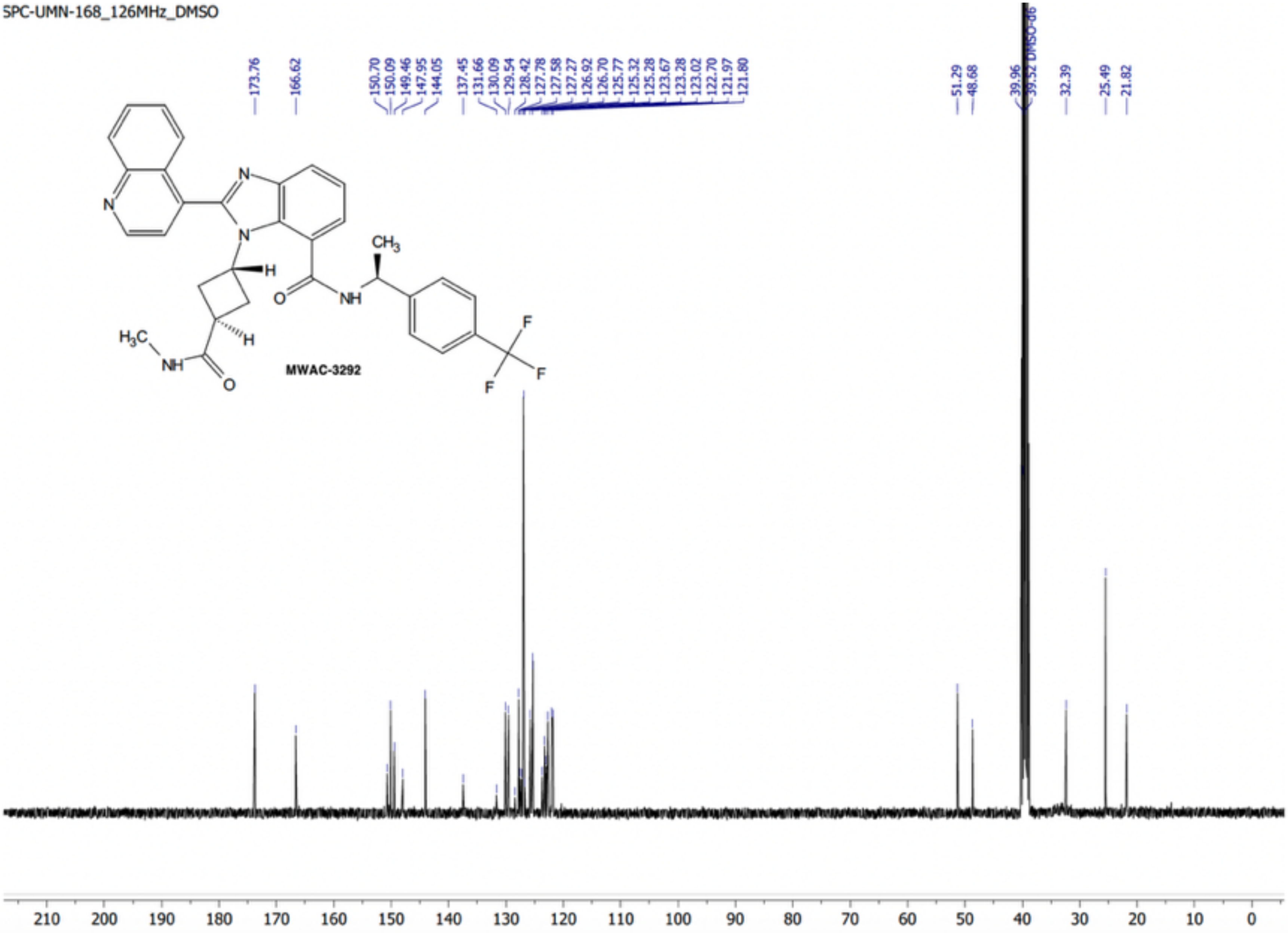

SPC-UMN-168_126MHz_DMSO
173.76
166.62
150.70
150.09
149.46
147.95
144.05
137.45
131.66
130.09
129.54
128.42
127.78
127.58
127.27
126.92
126.70
125.77
125.32
125.28
123.67
123.28
123.02
122.70
121.97
121.80
51.29
48.68
39.96
39.52 DMSO-d6
32.39
25.49
21.82
N
N
N
$CH_3$
H
O
NH
H
$H_3C$
NH
O
F
F
F
MWAC-3292
210 200 190 180 170 160 150 140 130 120 110 100 90 80 70 60 50 40 30 20 10 0

SPC-UMN-170_400MHz_DMSO

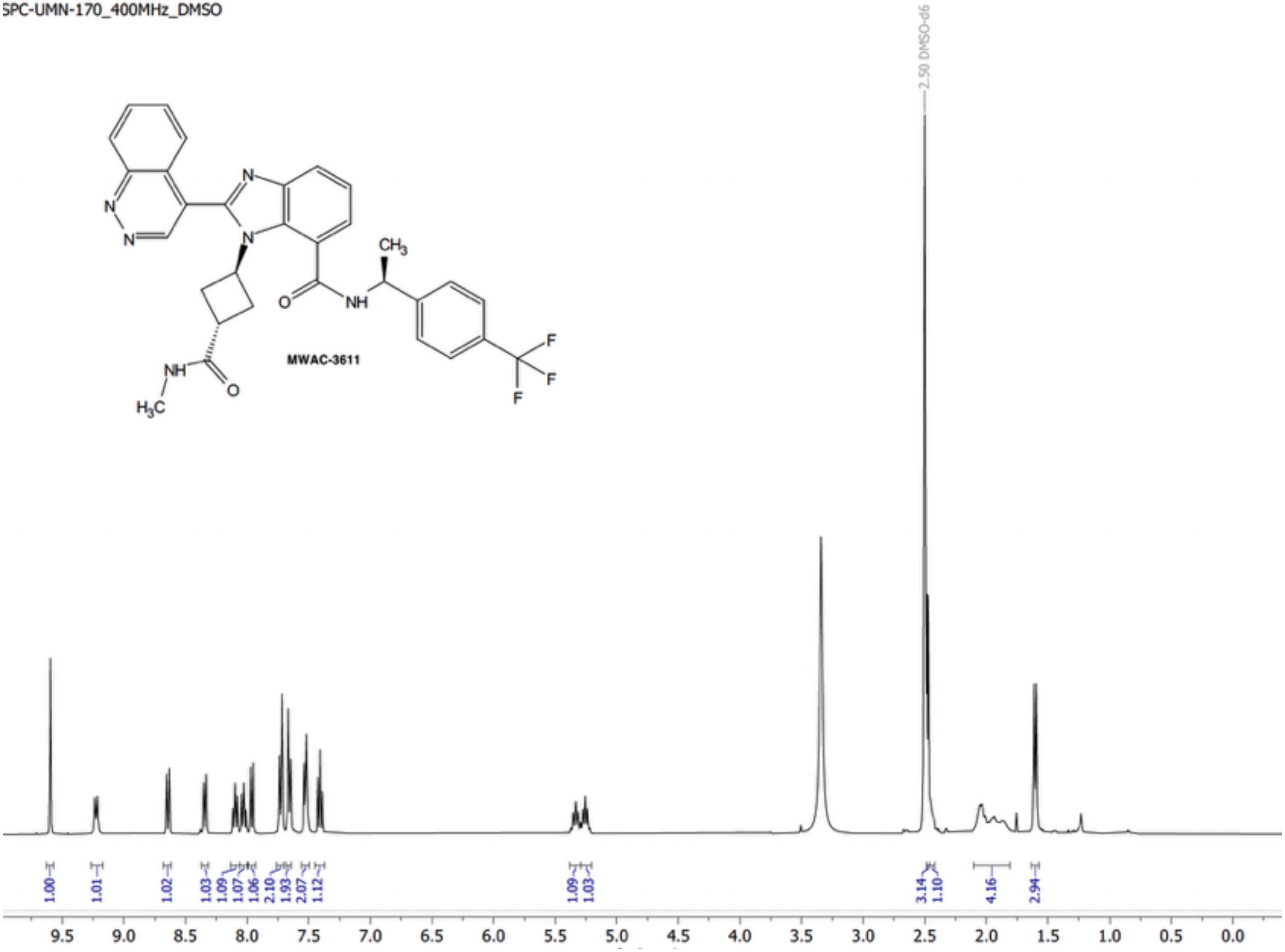

SPC-UMN-170_126MHz_DMSO

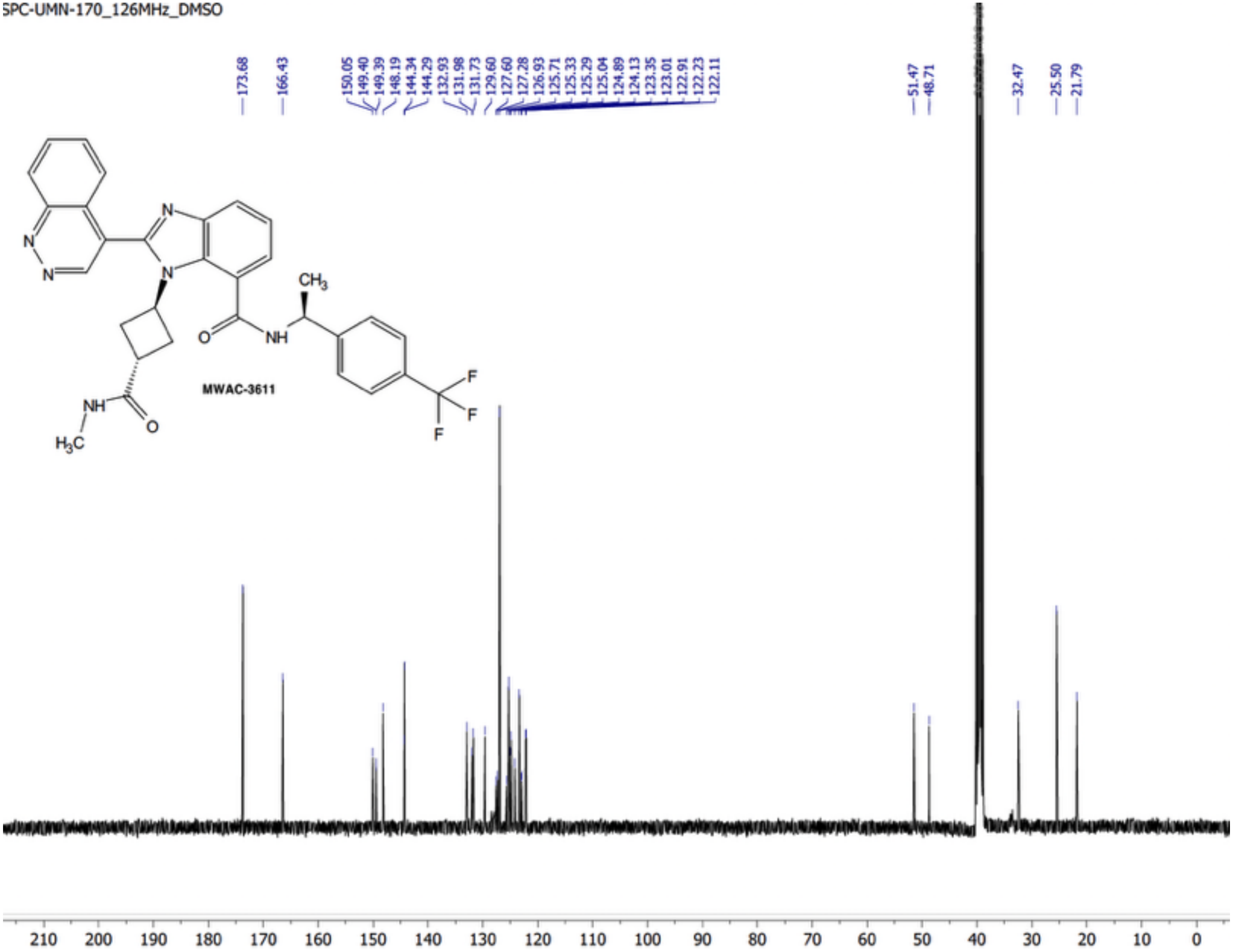

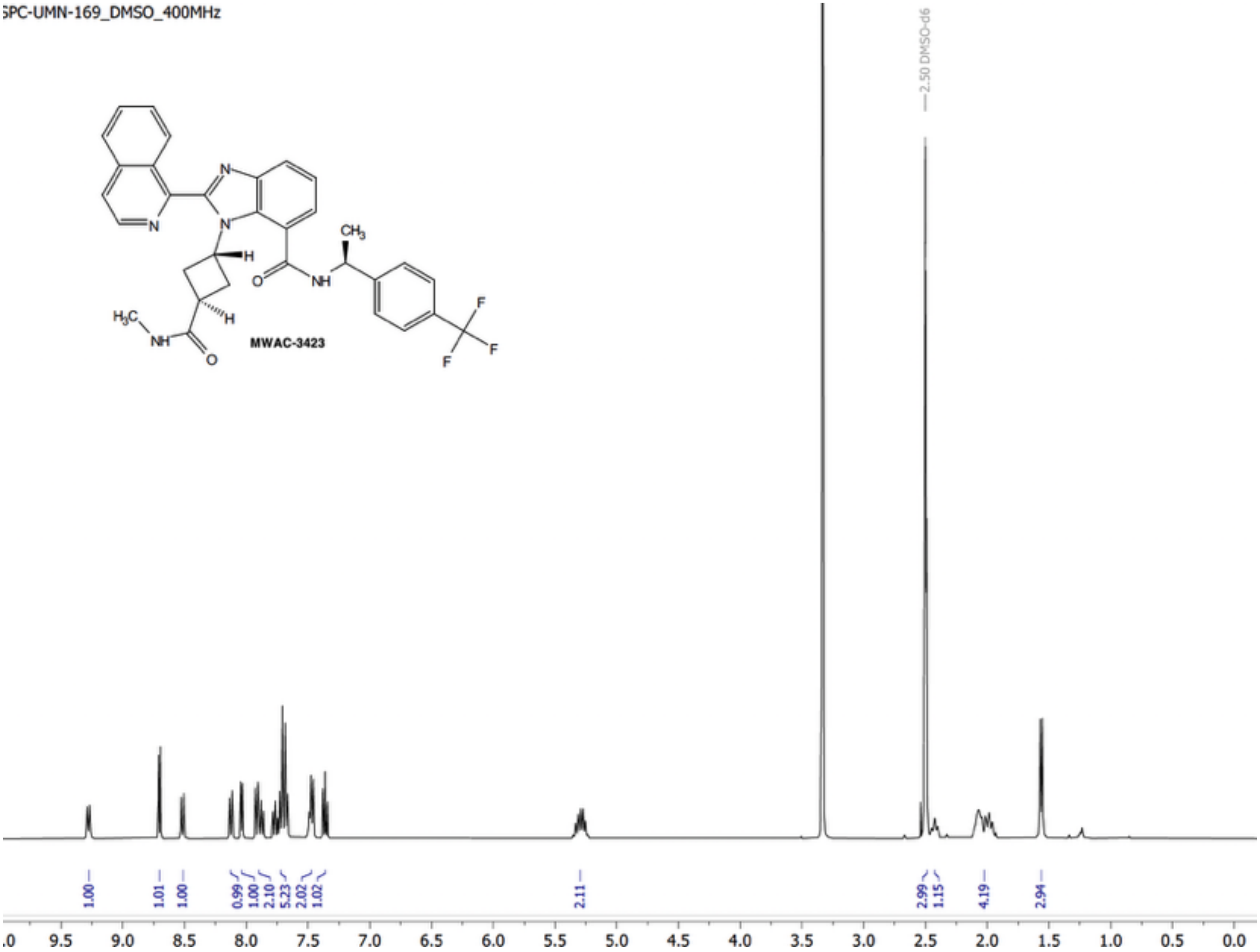

SPC-UMN-169_DMSO_400MHz
N
N
N
H
H
$CH_3$
O
NH
$H_3C$
NH
O
F
F
F
MWAC-3423
2.50 DMSO-d6
1.00
1.01
1.00
0.99
1.00
2.10
5.23
2.02
1.02
2.11
2.99
1.15
4.19
2.94
.0 9.5 9.0 8.5 8.0 7.5 7.0 6.5 6.0 5.5 5.0 4.5 4.0 3.5 3.0 2.5 2.0 1.5 1.0 0.5 0.0

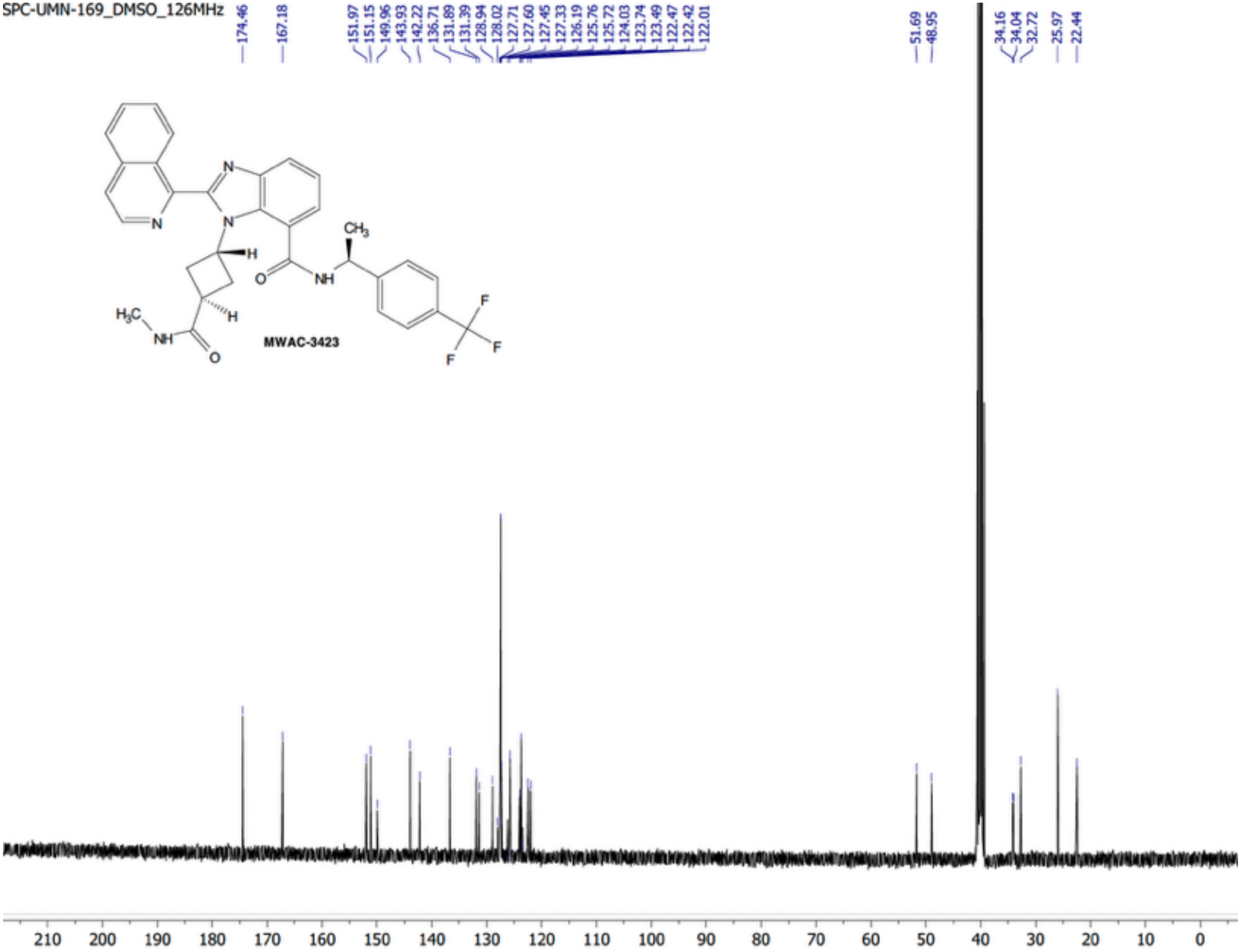

SPC-UMN-169_DMSO_126MHz
174.46
167.18
151.97
151.15
149.96
143.93
142.22
136.71
131.89
131.39
128.94
128.02
127.71
127.60
127.45
127.33
126.19
125.76
125.72
124.03
123.74
123.49
122.47
122.42
122.01
51.69
48.95
34.16
34.04
32.72
25.97
22.44
N
N
N
H
H
O
NH
$CH_3$
$H_3C$
NH
O
F
F
F
MWAC-3423
210 200 190 180 170 160 150 140 130 120 110 100 90 80 70 60 50 40 30 20 10 0

JMN1-112_400MHz_CDCl3

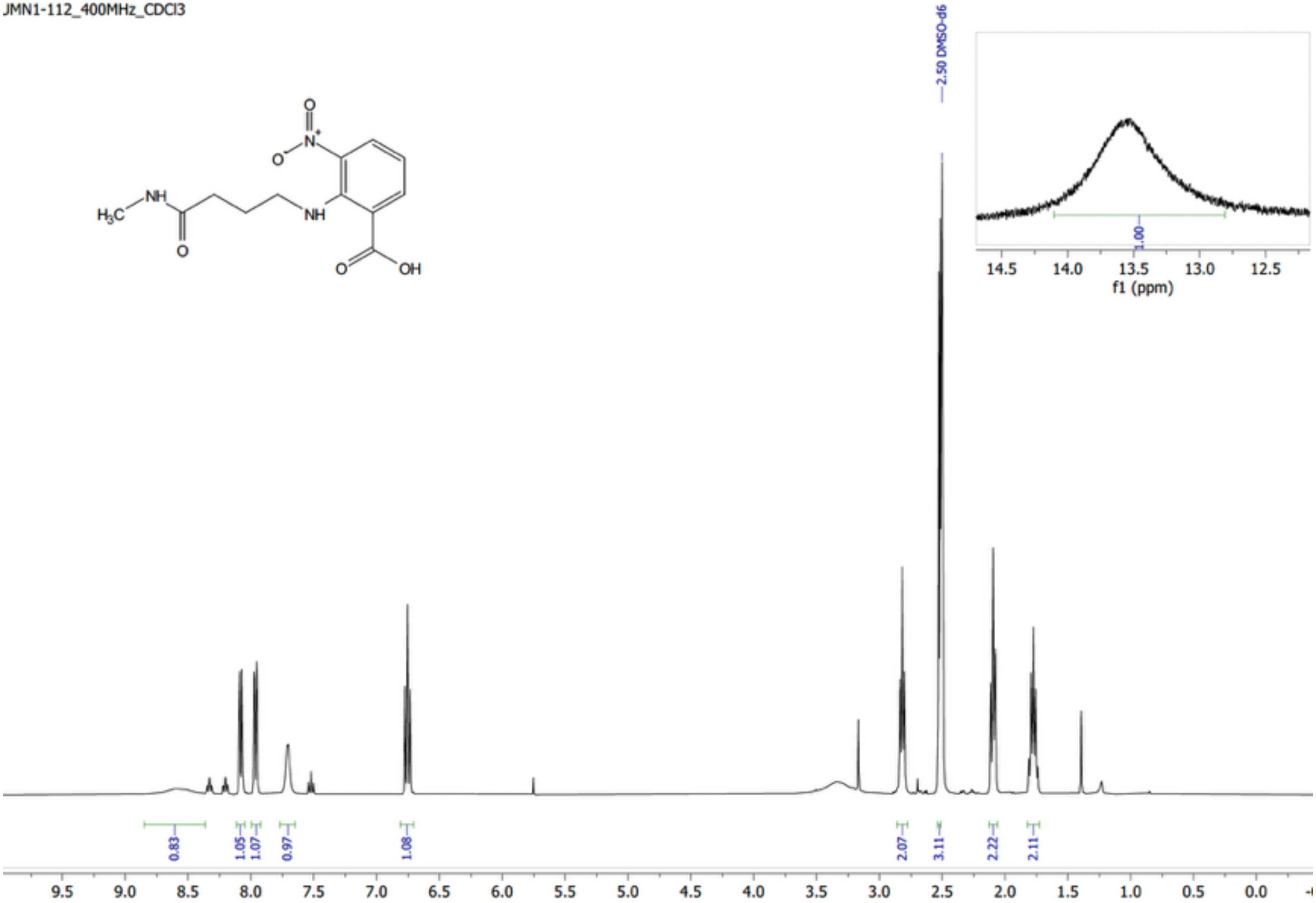

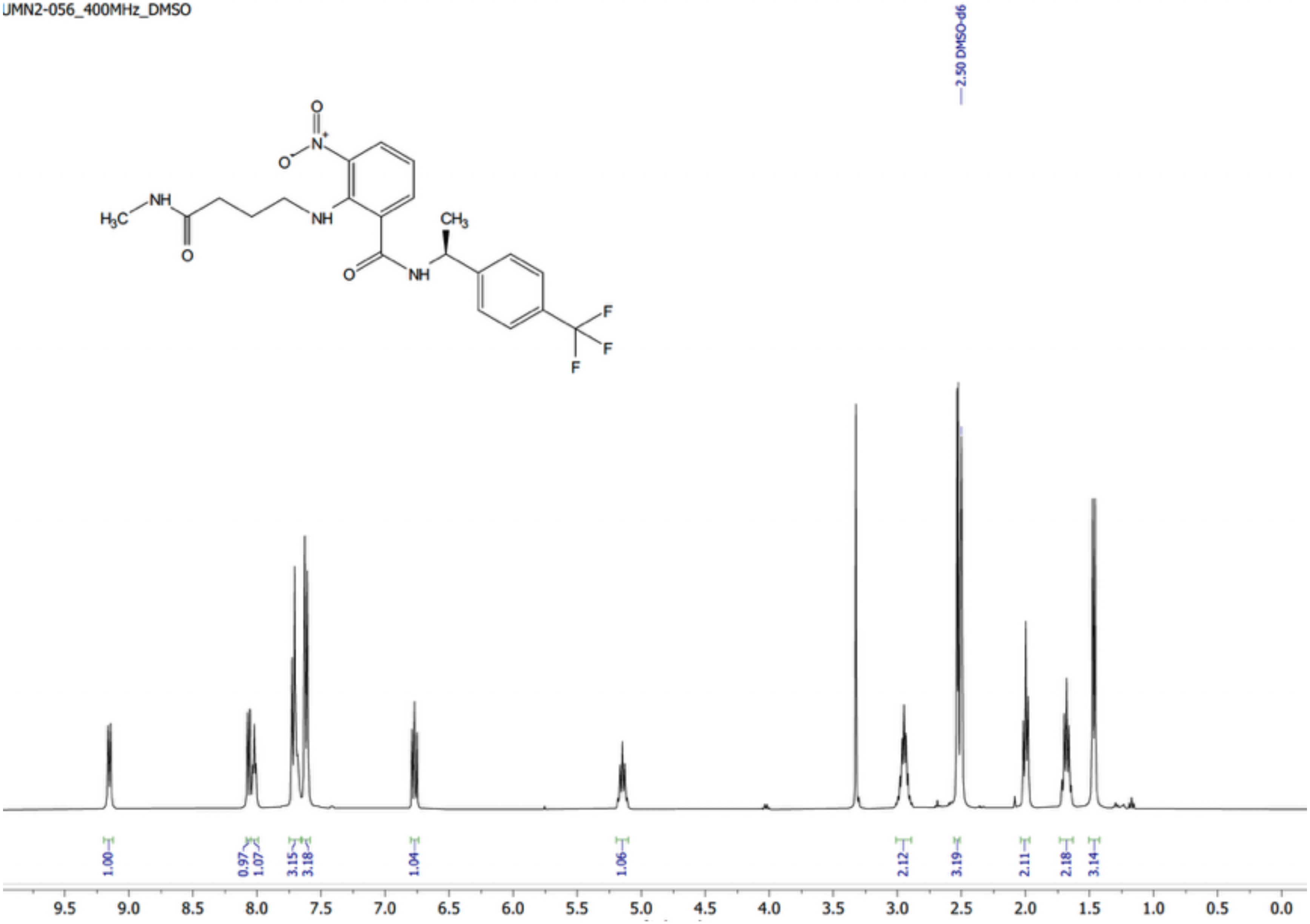

UMN2-056_400MHz_DMSO
2.50 DMSO-d6
O
$N^+$
$O^-$
NH
$H_3C$
NH
O
$CH_3$
O
NH
F
F
F
1.00
0.97
1.07
3.15
3.18
1.04
1.06
2.12
3.19
2.11
2.18
3.14
9.5 9.0 8.5 8.0 7.5 7.0 6.5 6.0 5.5 5.0 4.5 4.0 3.5 3.0 2.5 2.0 1.5 1.0 0.5 0.0

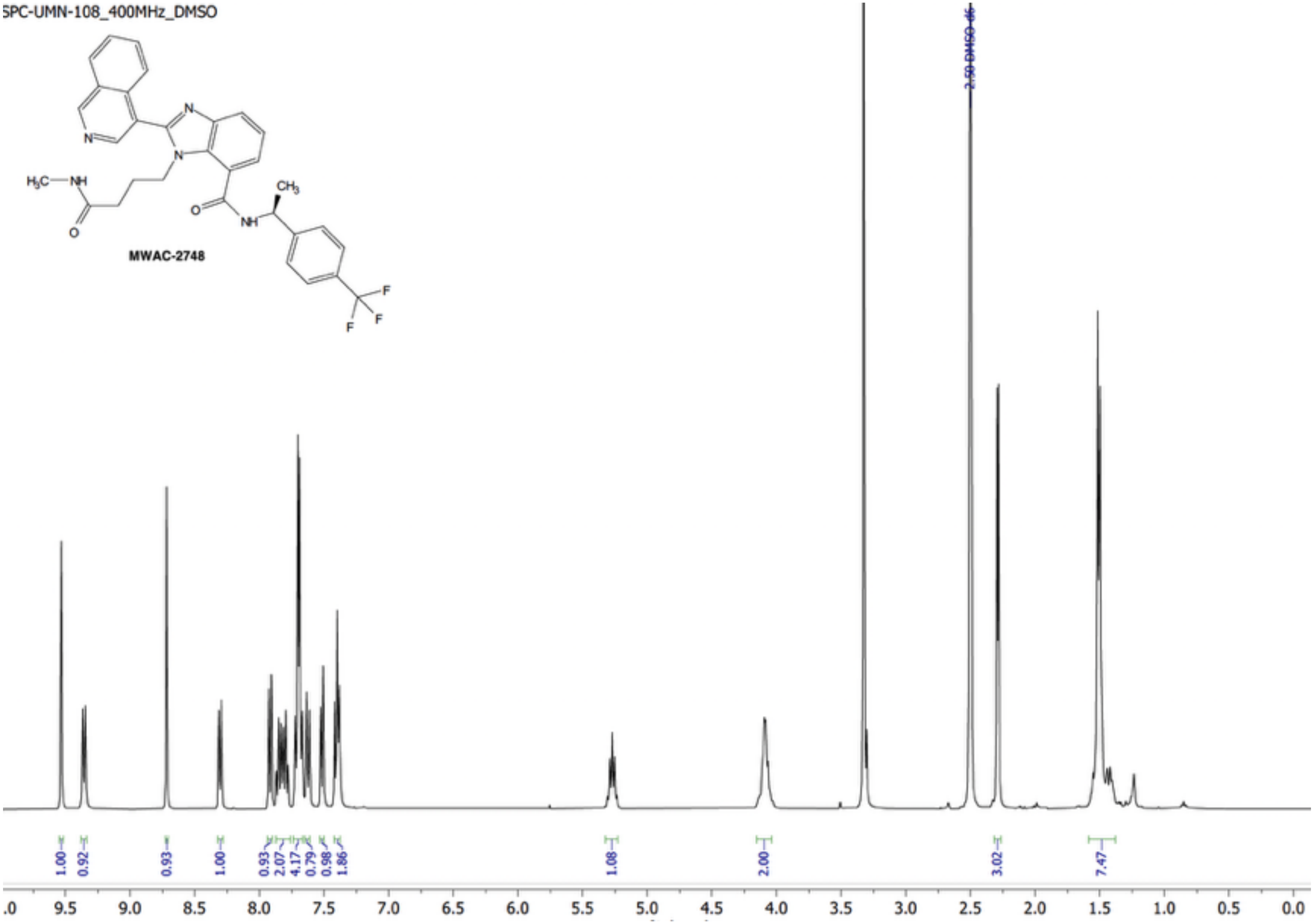

SPC-UMN-108_400MHz_DMSO
N
N
N
$H_3C$
NH
O
O
NH
$CH_3$
F
F
F
MWAC-2748
2.50 DMSO-d6
1.00
0.92
0.93
1.00
0.93
2.07
4.17
0.79
0.98
1.86
1.08
2.00
3.02
7.47
.0 9.5 9.0 8.5 8.0 7.5 7.0 6.5 6.0 5.5 5.0 4.5 4.0 3.5 3.0 2.5 2.0 1.5 1.0 0.5 0.0

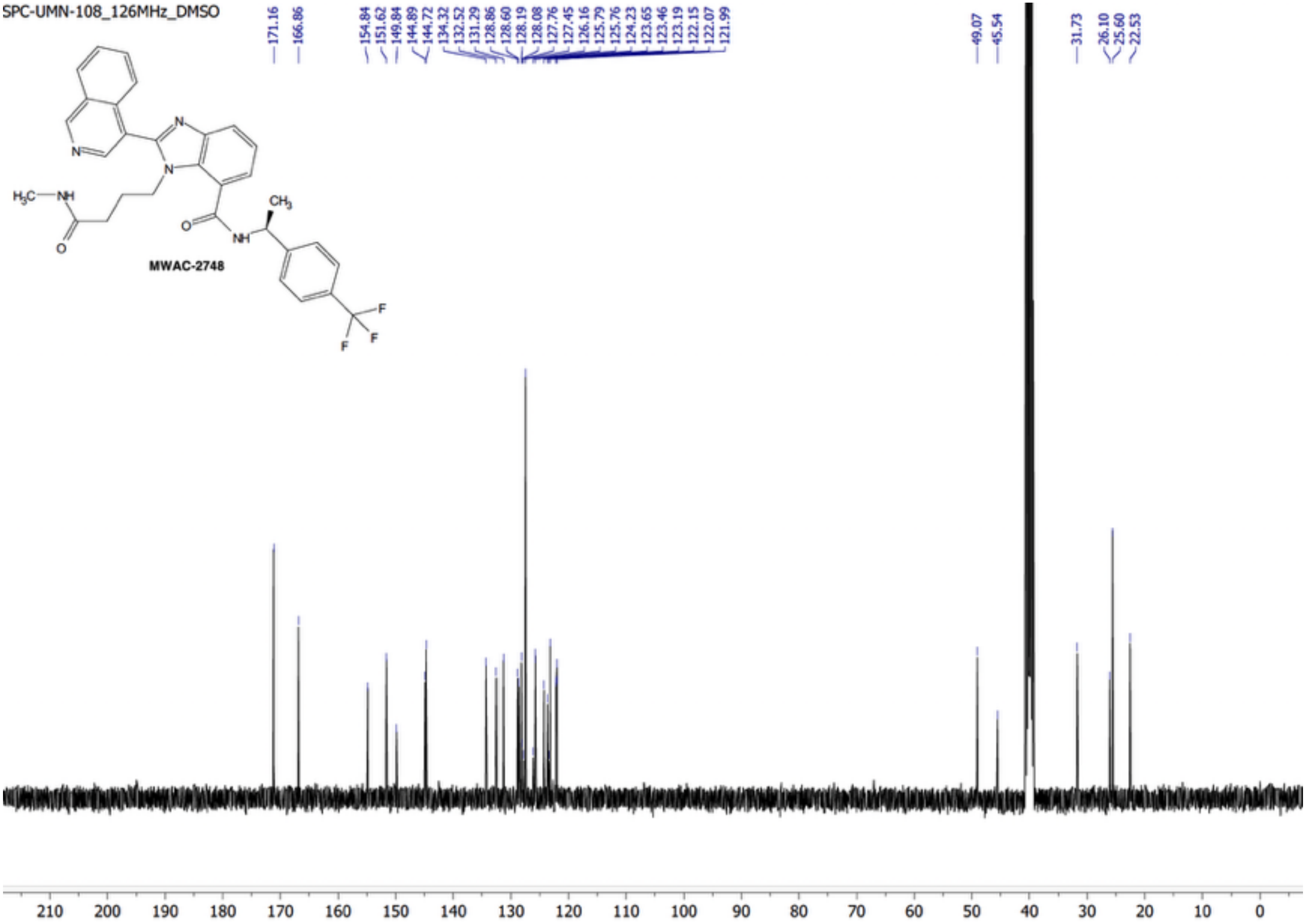

SPC-UMN-108_126MHz_DMSO
171.16
166.86
154.84
151.62
149.84
144.89
144.72
134.32
132.52
131.29
128.86
128.60
128.19
128.08
127.76
127.45
126.16
125.79
125.76
124.23
123.65
123.46
123.19
122.15
122.07
121.99
49.07
45.54
31.73
26.10
25.60
22.53
N
N
N
$H_3C$
NH
O
O
NH
$CH_3$
F
F
F
MWAC-2748
210 200 190 180 170 160 150 140 130 120 110 100 90 80 70 60 50 40 30 20 10 0

SPC-UMN-112_400MHz_DMSO

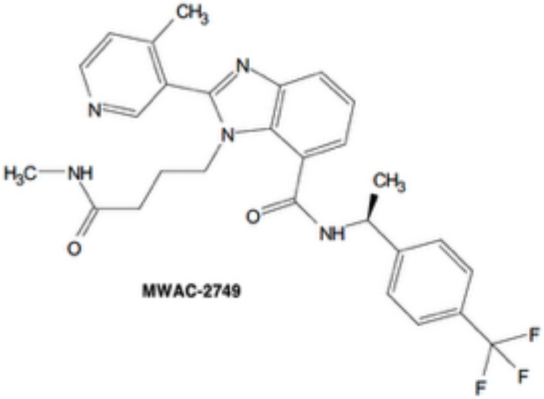


**MWAC-2749**

—2.50 DMSO-d6

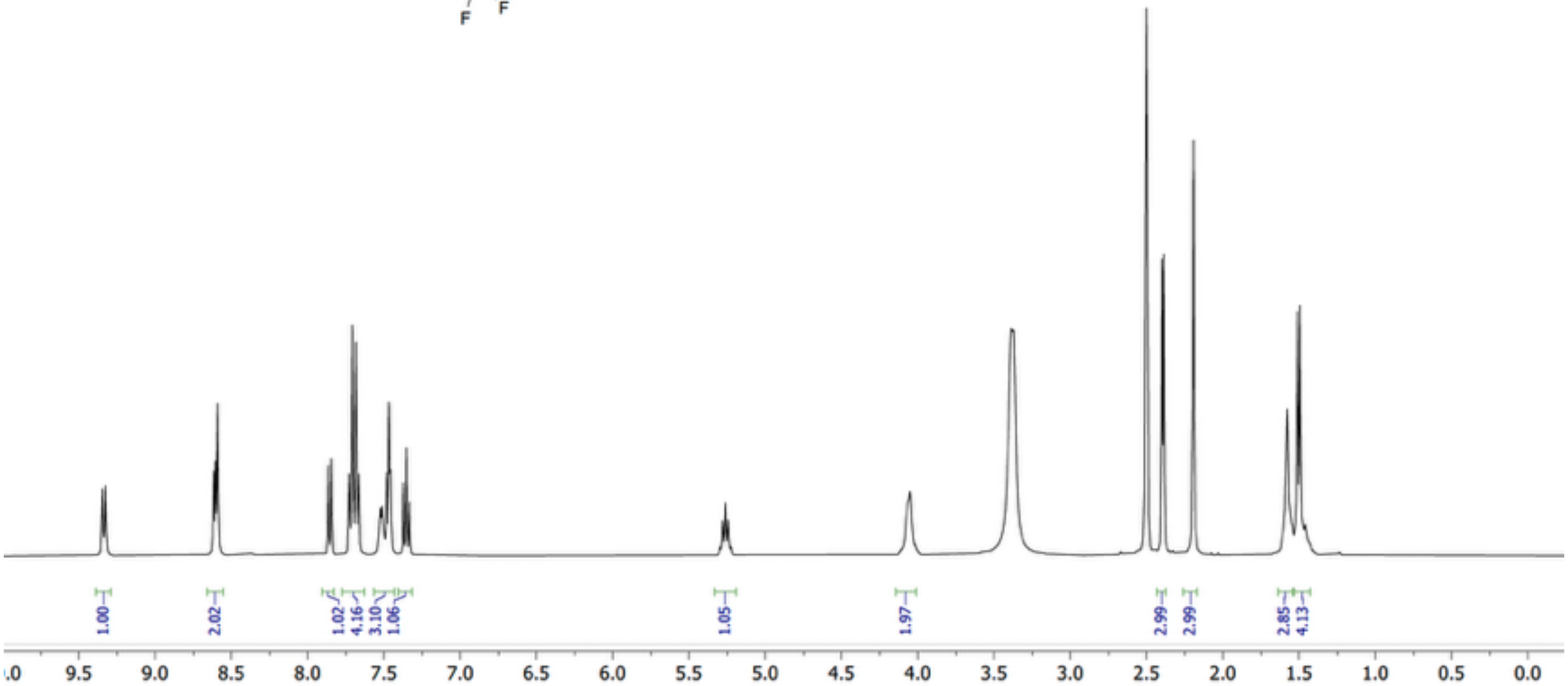

SPC-UMN-112_126MHz_DMSO

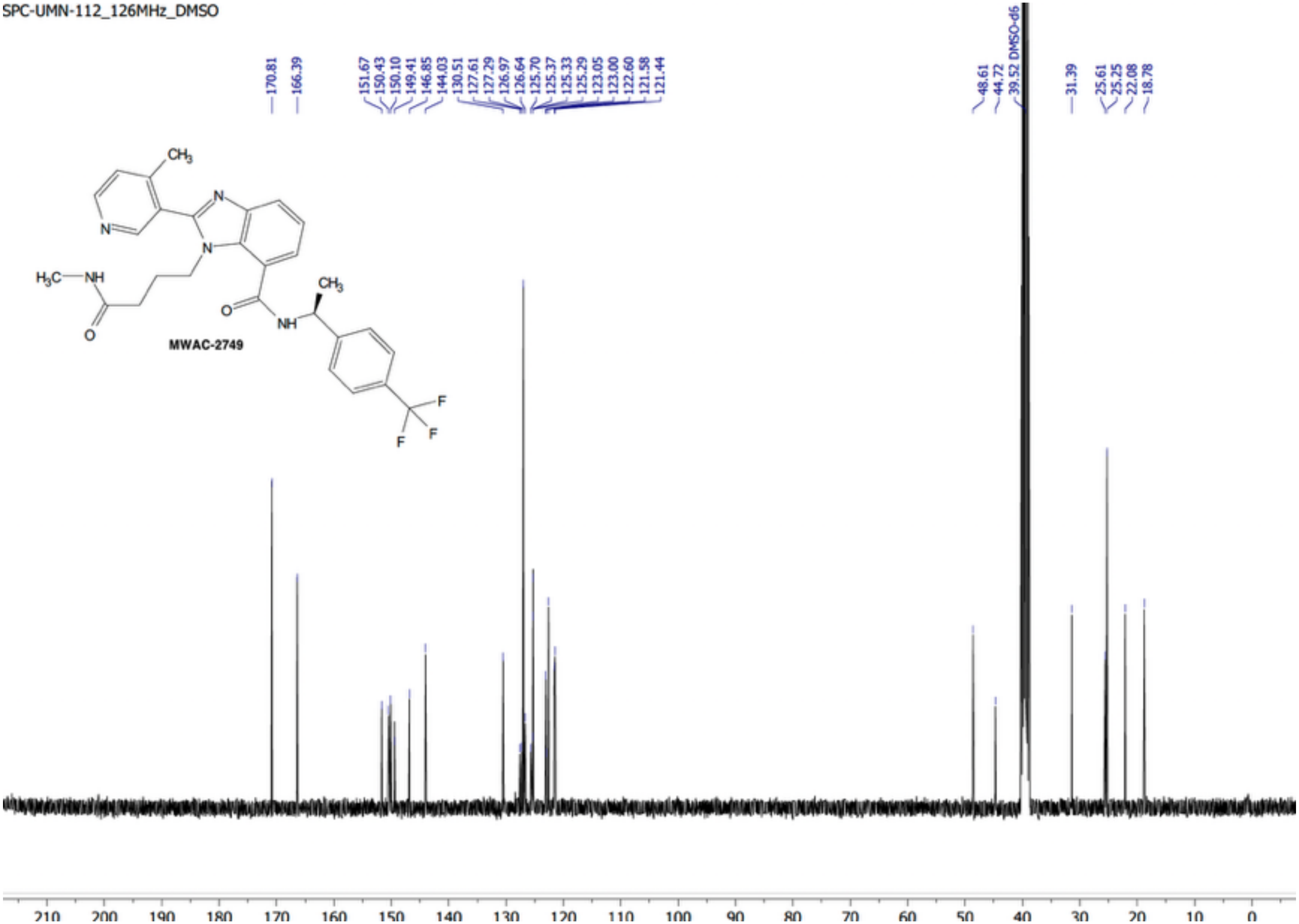

SPC-UMN_121_400MHz_DMSO

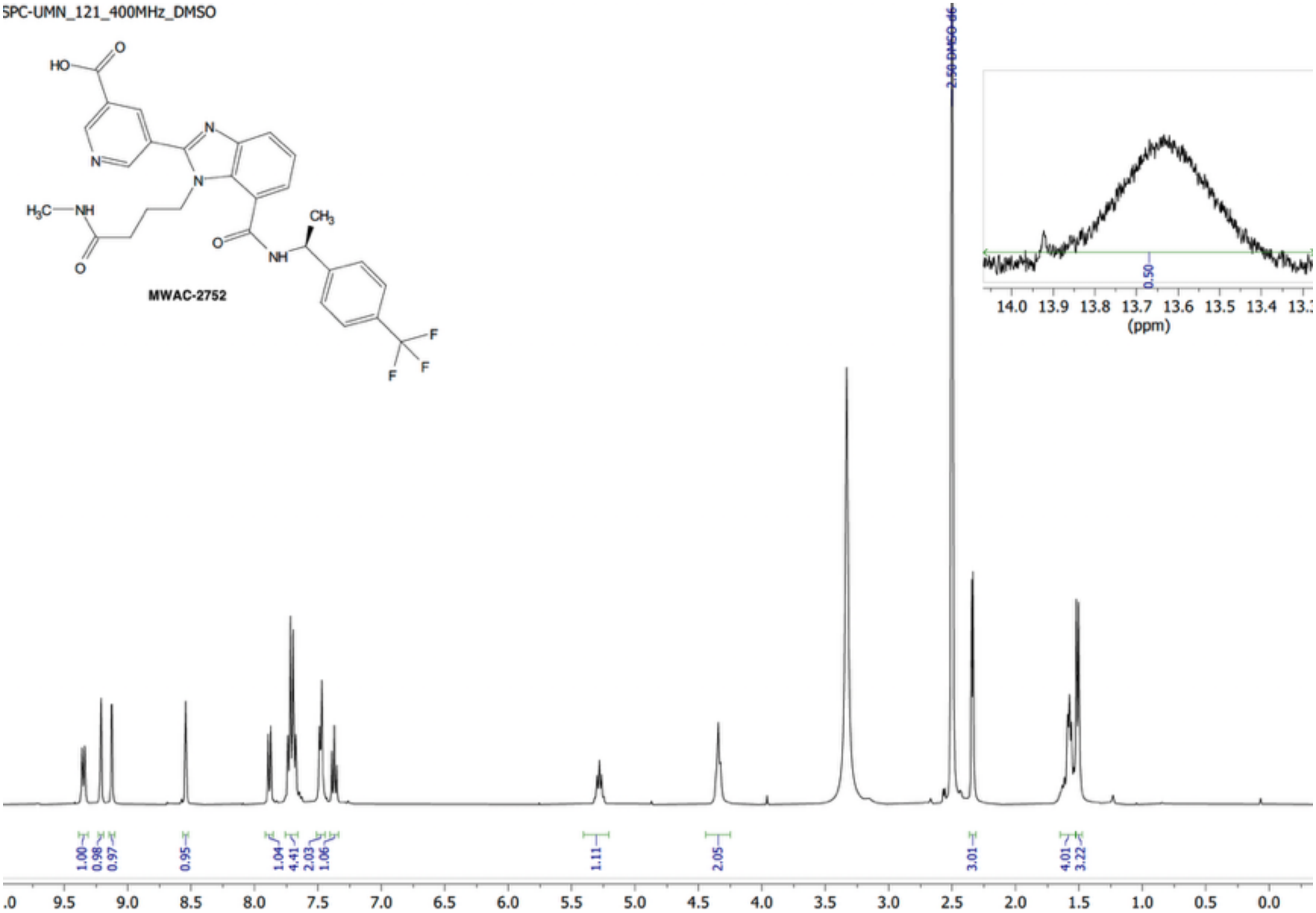

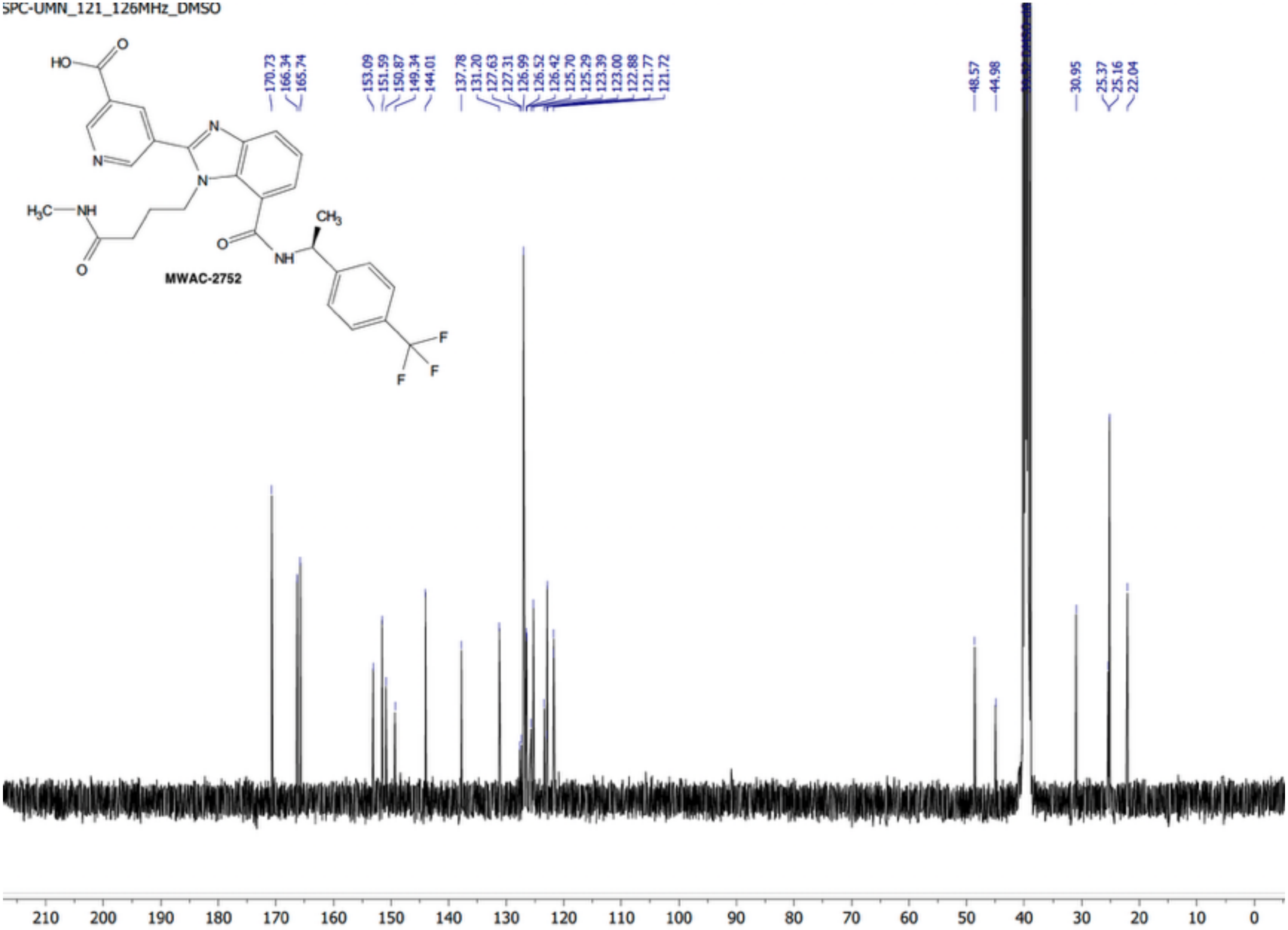

SPC-UMN_121_126MHz_DMSO
170.73
166.34
165.74
153.09
151.59
150.87
149.34
144.01
137.78
131.20
127.63
127.31
126.99
126.52
126.42
125.70
125.29
123.39
123.00
122.88
121.77
121.72
48.57
44.98
30.95
25.37
25.16
22.04
HO
O
N
N
N
$H_3C$
NH
O
O
NH
$CH_3$
F
F
F
MWAC-2752
210 200 190 180 170 160 150 140 130 120 110 100 90 80 70 60 50 40 30 20 10 0

SPC-UMN-114_400MHz_DMSO

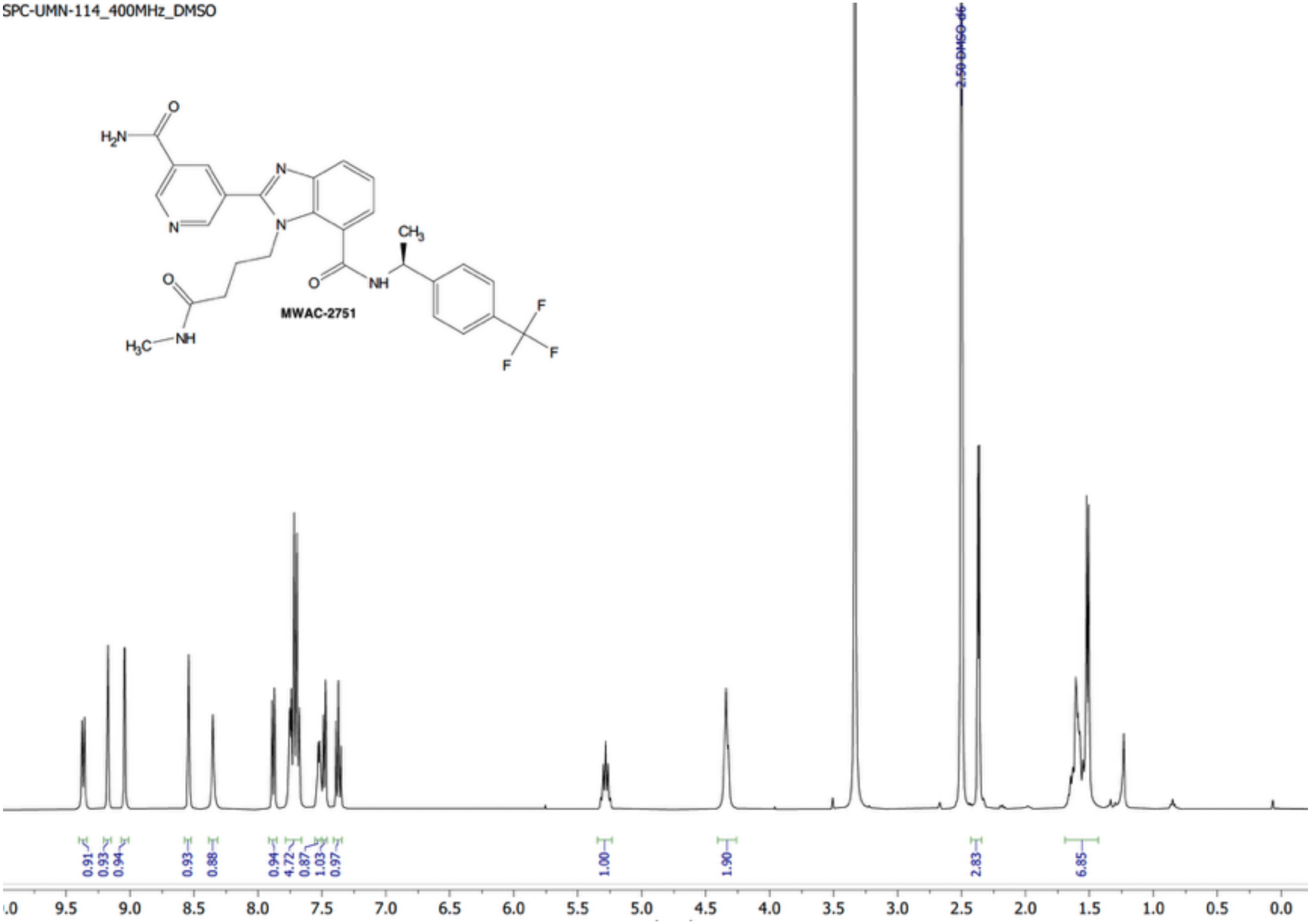

SPC-UMN-114_126MHz_DMSO

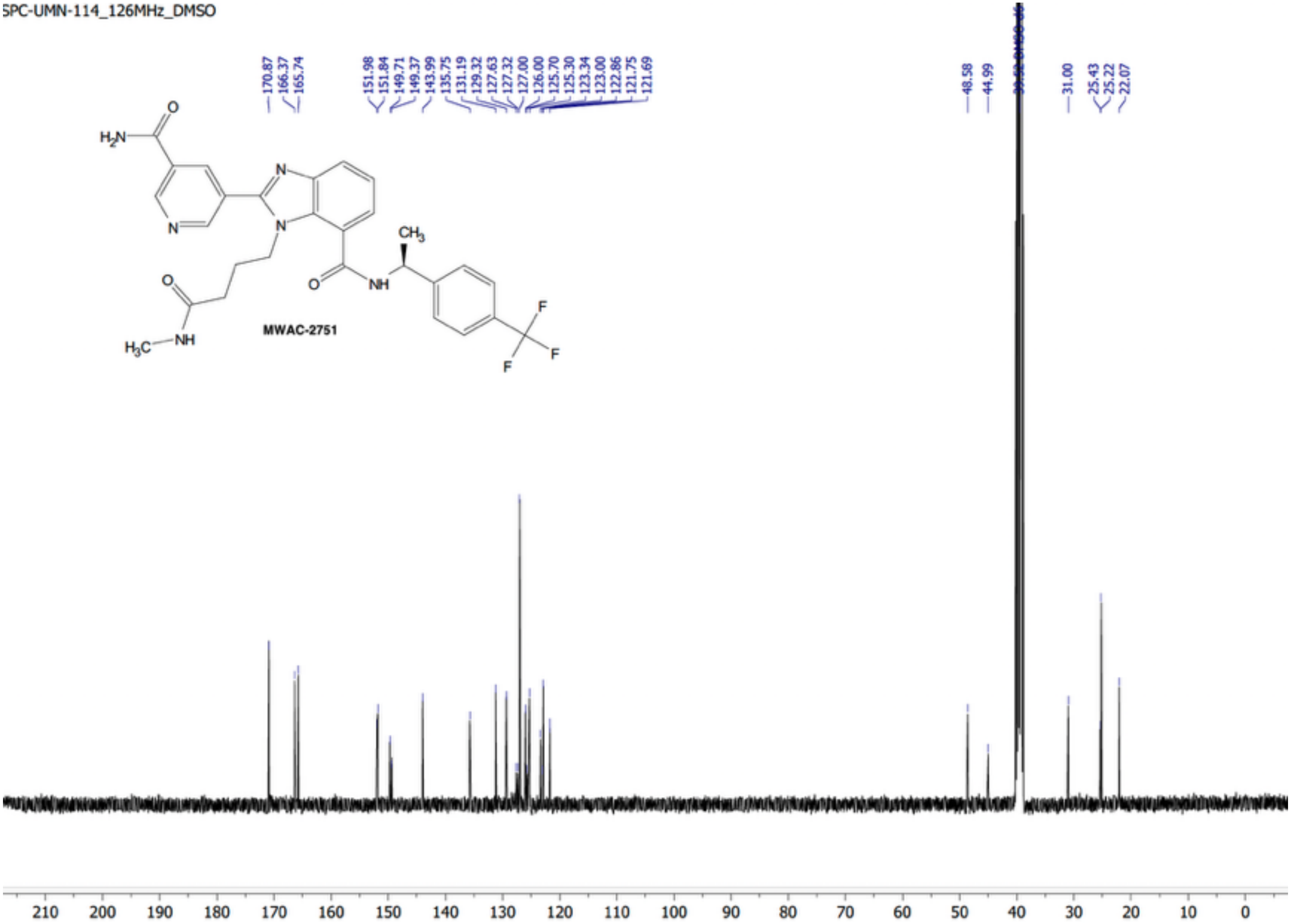

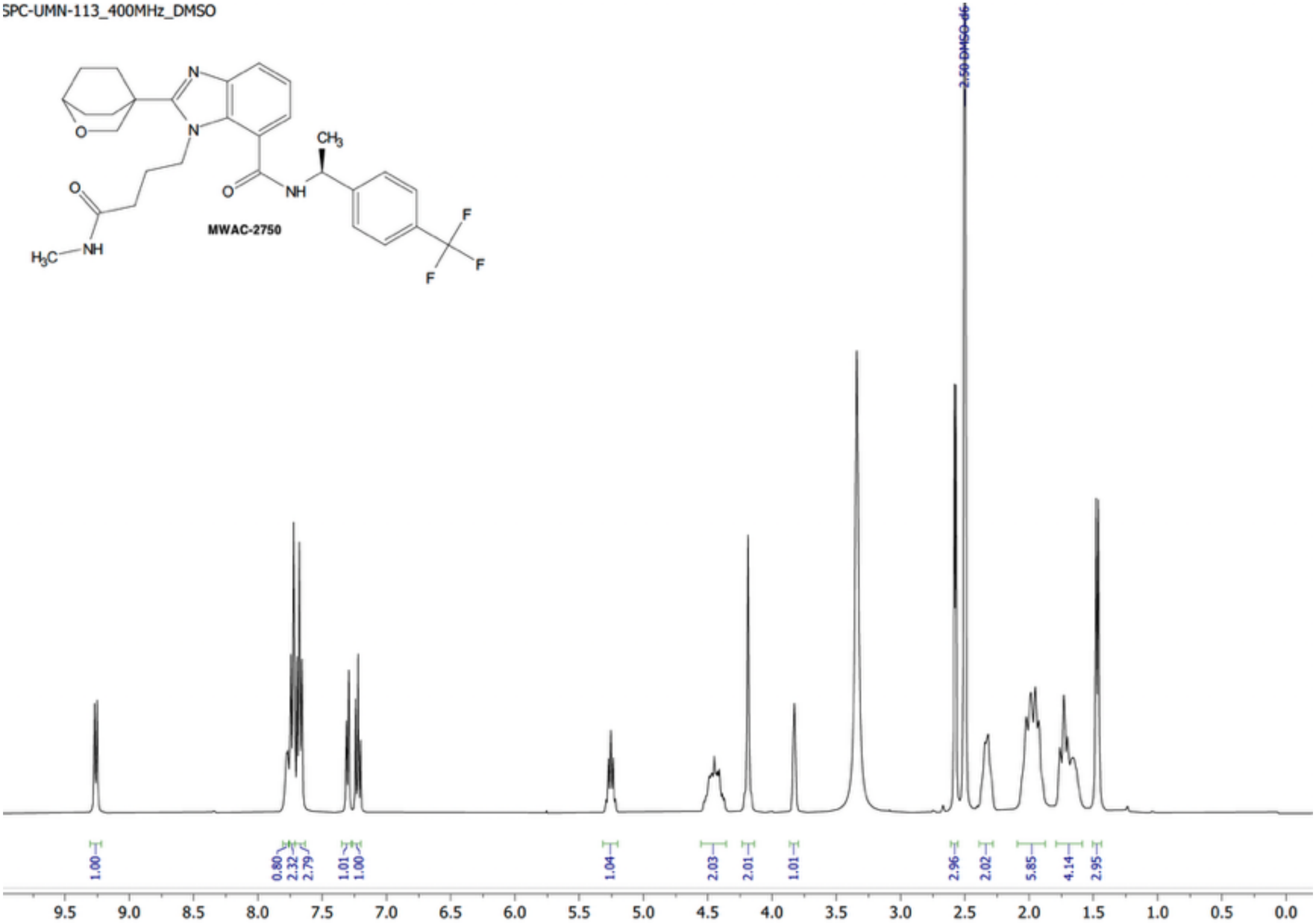

SPC-UMN-113_400MHz_DMSO
N
N
O
O
NH
$CH_3$
O
NH
$H_3C$
F
F
F
MWAC-2750
2.50 DMSO-d6
1.00
0.80
2.32
2.79
1.01
1.00
1.04
2.03
2.01
1.01
2.96
2.02
5.85
4.14
2.95
9.5 9.0 8.5 8.0 7.5 7.0 6.5 6.0 5.5 5.0 4.5 4.0 3.5 3.0 2.5 2.0 1.5 1.0 0.5 0.0

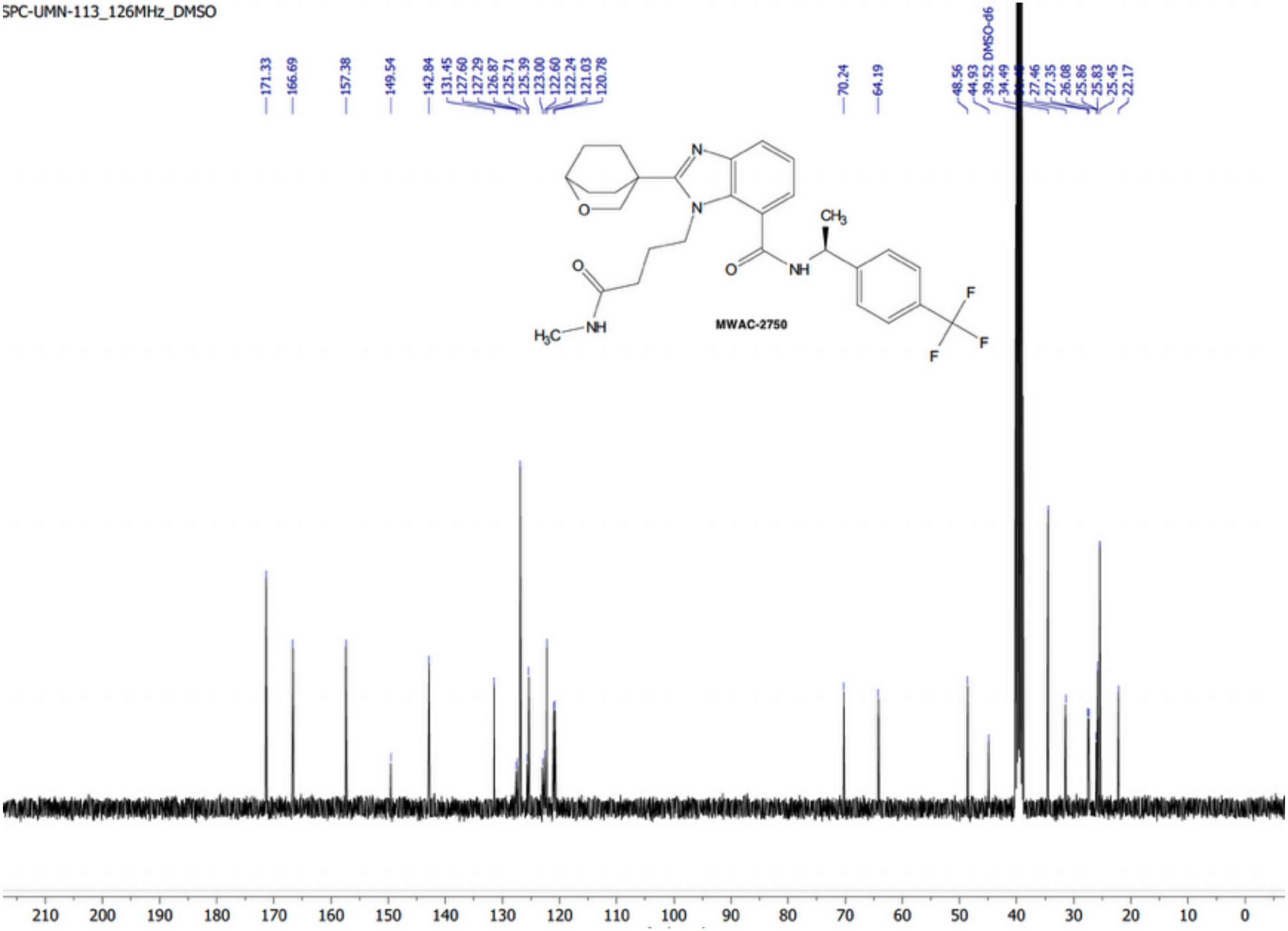

SPC-UMN-113_126MHz_DMSO
171.33
166.69
157.38
149.54
142.84
131.45
127.60
127.29
126.87
125.71
125.39
123.00
122.60
122.24
121.03
120.78
70.24
64.19
48.56
44.93
39.52 DMSO-d6
34.49
31.45
27.46
27.35
26.08
25.86
25.83
25.45
22.17
N
N
O
O
NH
$H_3C$
O
NH
$CH_3$
F
F
F
MWAC-2750
210 200 190 180 170 160 150 140 130 120 110 100 90 80 70 60 50 40 30 20 10 0

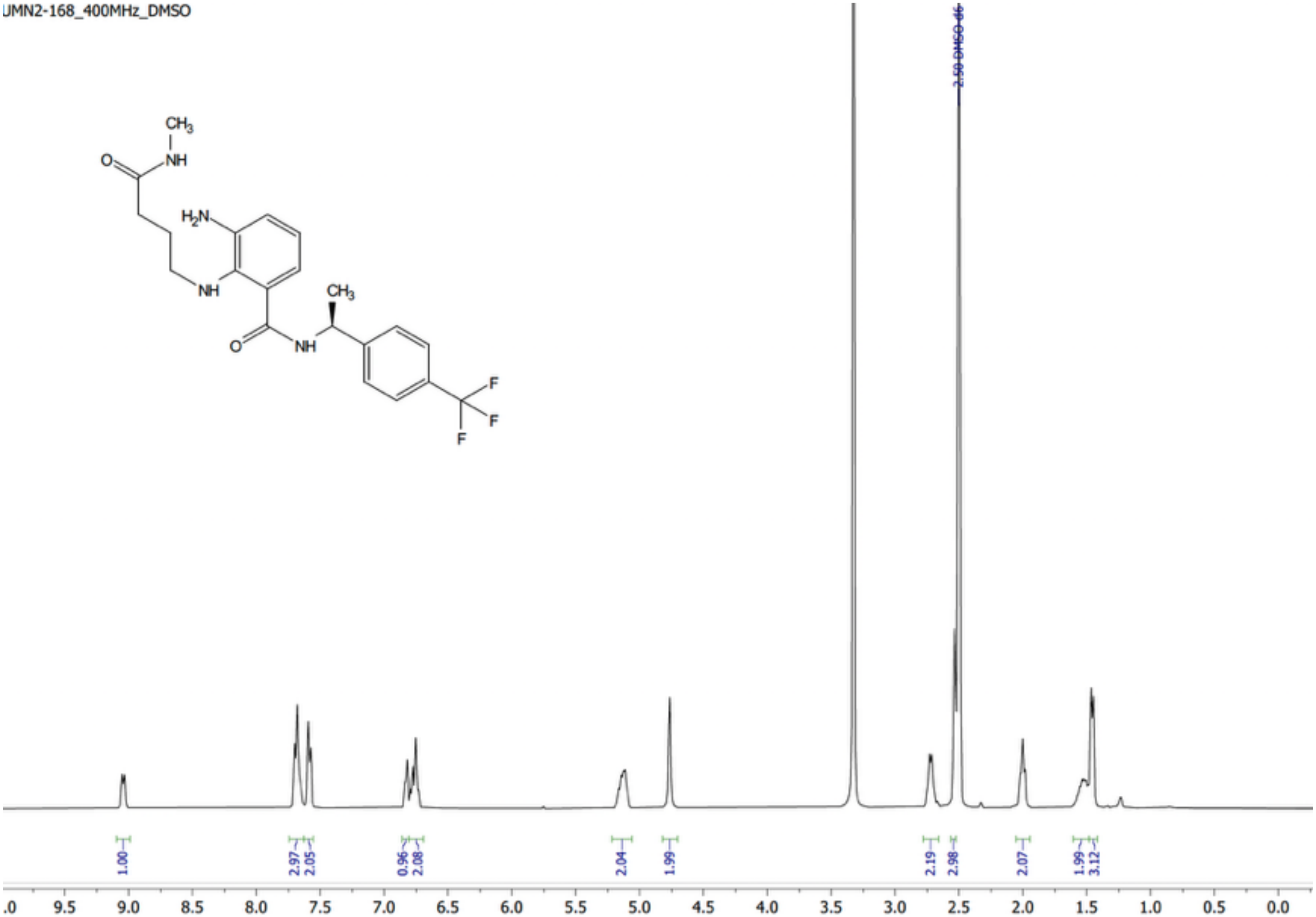

JMN2-168_400MHz_DMSO
2.50 DMSO-d6
$CH_3$
O
NH
$H_2N$
NH
$CH_3$
O
NH
F
F
F
1.00
2.97
2.05
0.96
2.08
2.04
1.99
2.19
2.98
2.07
1.99
3.12
.0 9.5 9.0 8.5 8.0 7.5 7.0 6.5 6.0 5.5 5.0 4.5 4.0 3.5 3.0 2.5 2.0 1.5 1.0 0.5 0.0

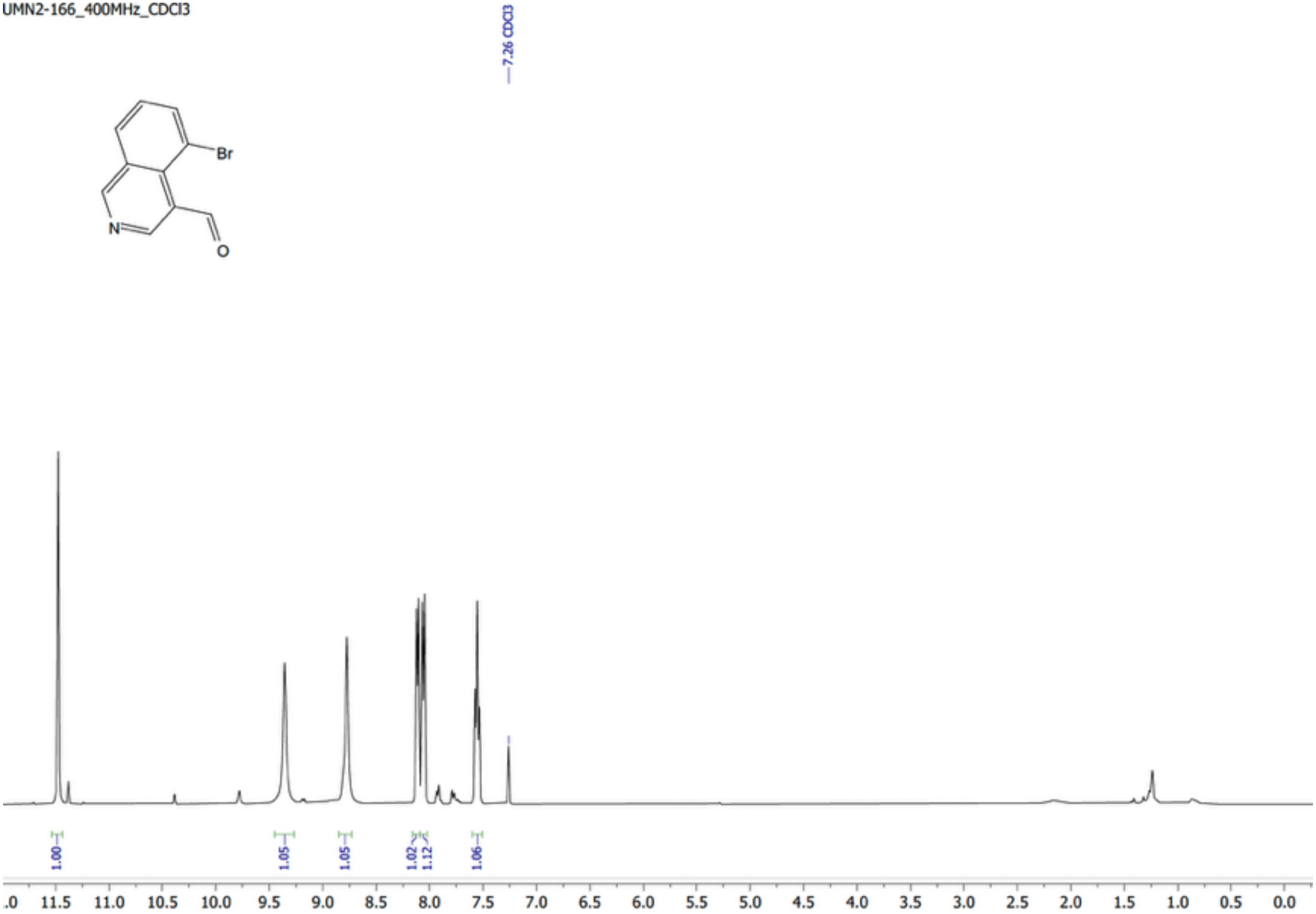

UMN2-166_400MHz_CDCl3
7.26 CDCl3
Br
N
O
1.00
1.05
1.05
1.02
1.12
1.06
.0 11.5 11.0 10.5 10.0 9.5 9.0 8.5 8.0 7.5 7.0 6.5 6.0 5.5 5.0 4.5 4.0 3.5 3.0 2.5 2.0 1.5 1.0 0.5 0.0

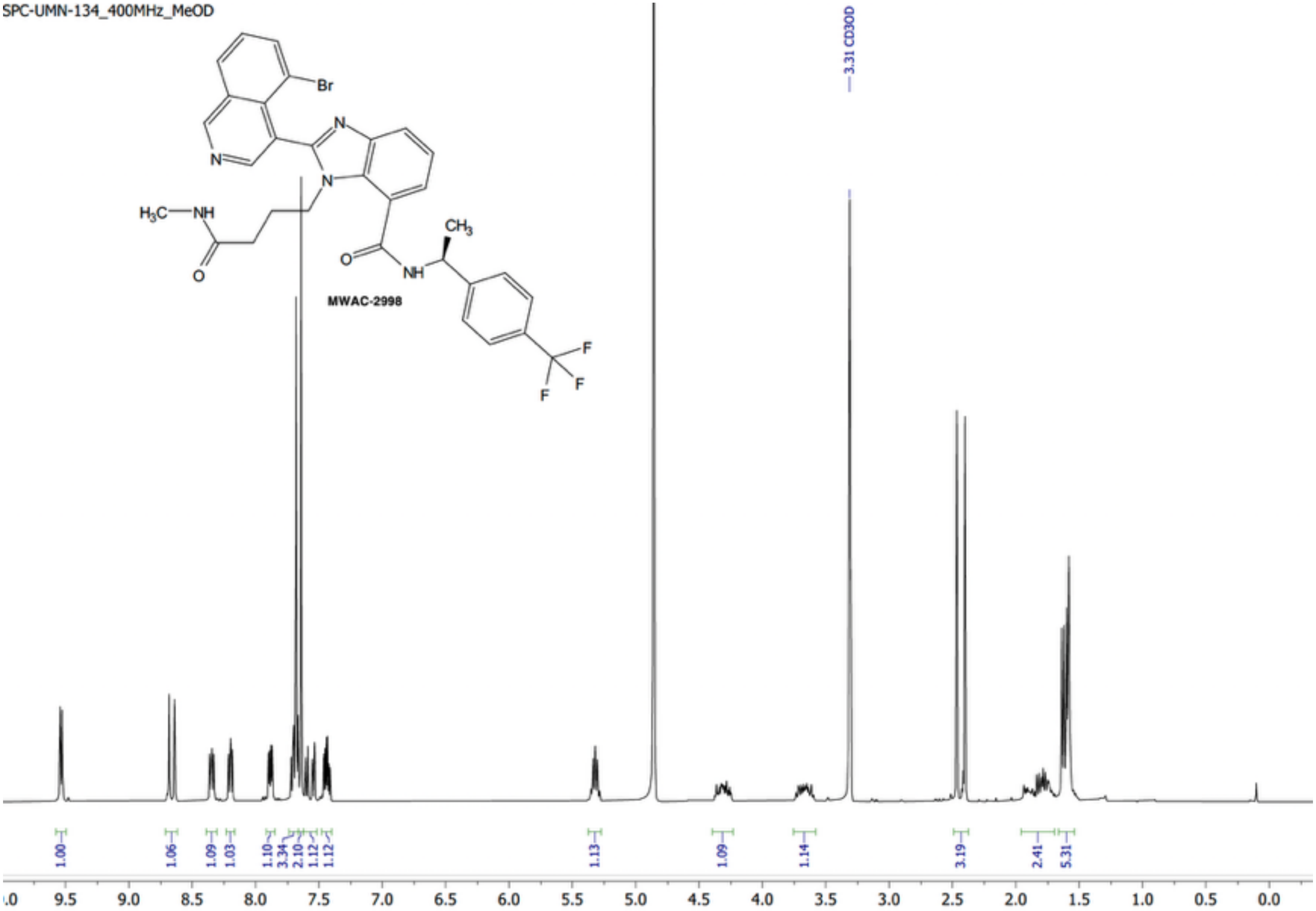

SPC-UMN-134_400MHz_MeOD
3.31 CD3OD
Br
N
N
N
$H_3C$
NH
O
O
NH
$CH_3$
F
F
F
MWAC-2998
1.00
1.06
1.09
1.03
1.10
3.34
2.10
1.12
1.12
1.13
1.09
1.14
3.19
2.41
5.31
.0 9.5 9.0 8.5 8.0 7.5 7.0 6.5 6.0 5.5 5.0 4.5 4.0 3.5 3.0 2.5 2.0 1.5 1.0 0.5 0.0

SPC-UMN-134_126MHz_DMSO

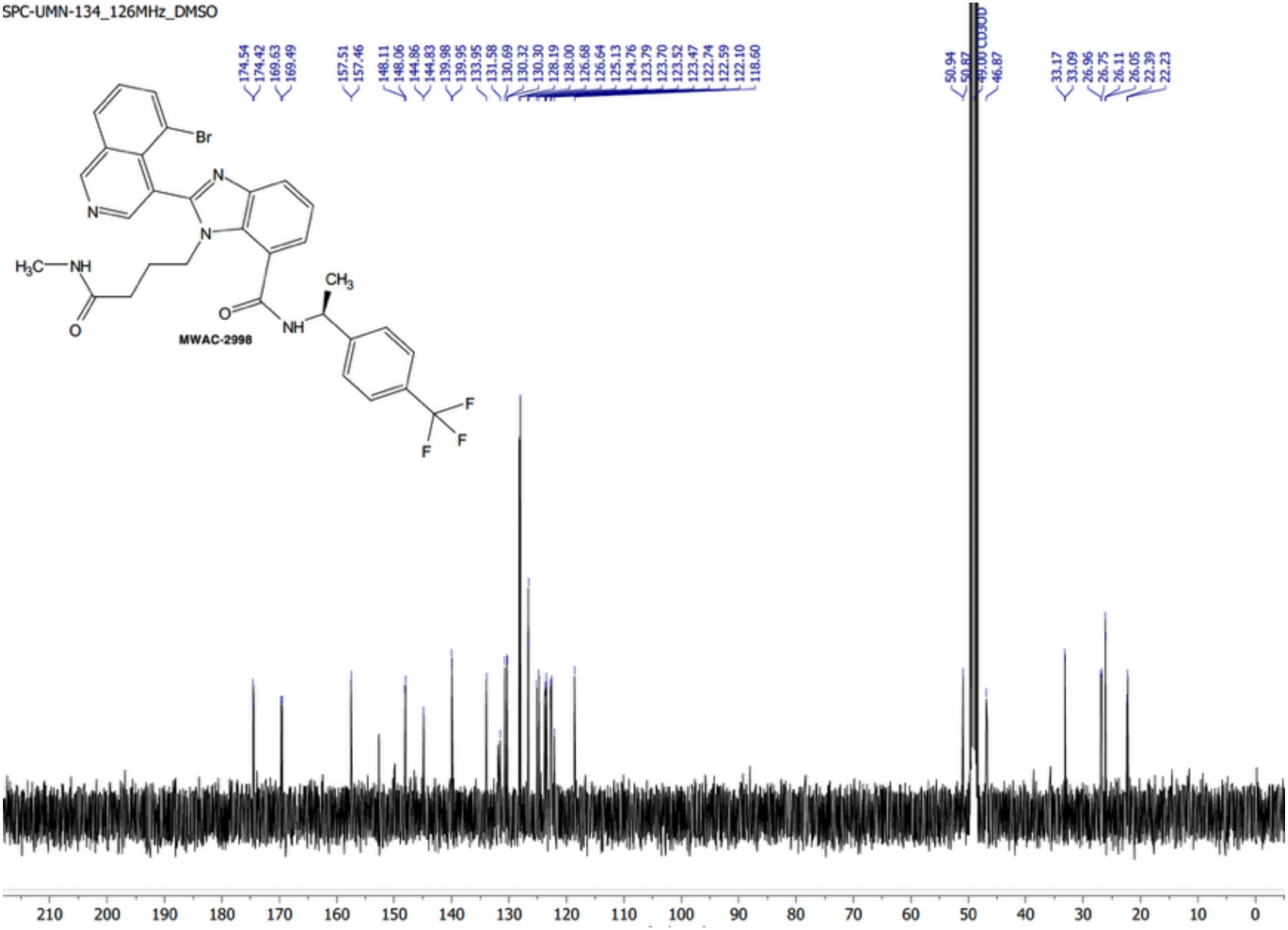

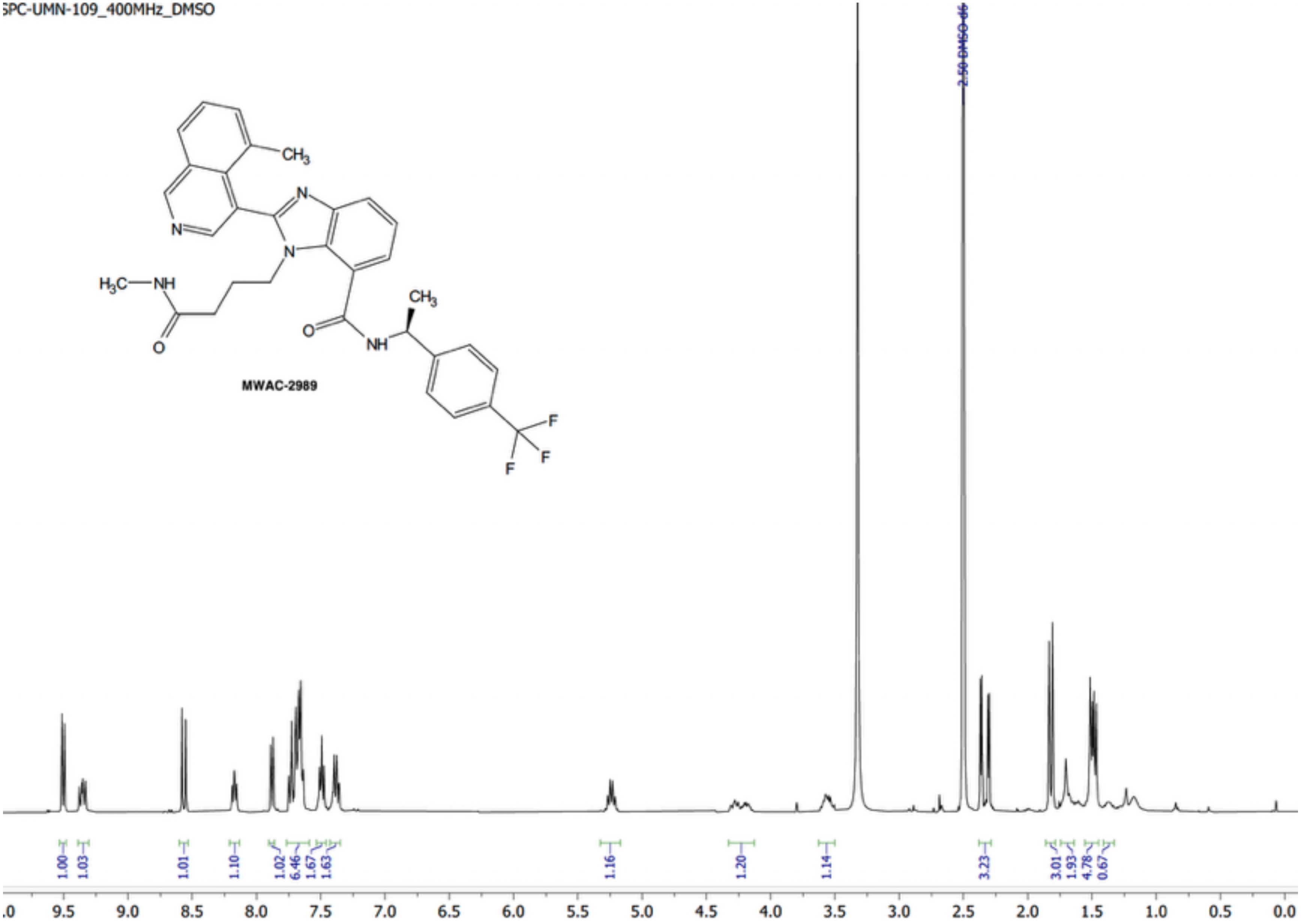

SPC-UMN-109_400MHz_DMSO
2.50 DMSO-d6
$CH_3$
N
N
N
$H_3C$—NH
O
O
NH
$CH_3$
F
F
F
MWAC-2989
1.00
1.03
1.01
1.10
1.02
6.46
1.67
1.63
1.16
1.20
1.14
3.23
3.01
1.93
4.78
0.67
.0 9.5 9.0 8.5 8.0 7.5 7.0 6.5 6.0 5.5 5.0 4.5 4.0 3.5 3.0 2.5 2.0 1.5 1.0 0.5 0.0

SPC-UMN-109_376MHz_DMSO

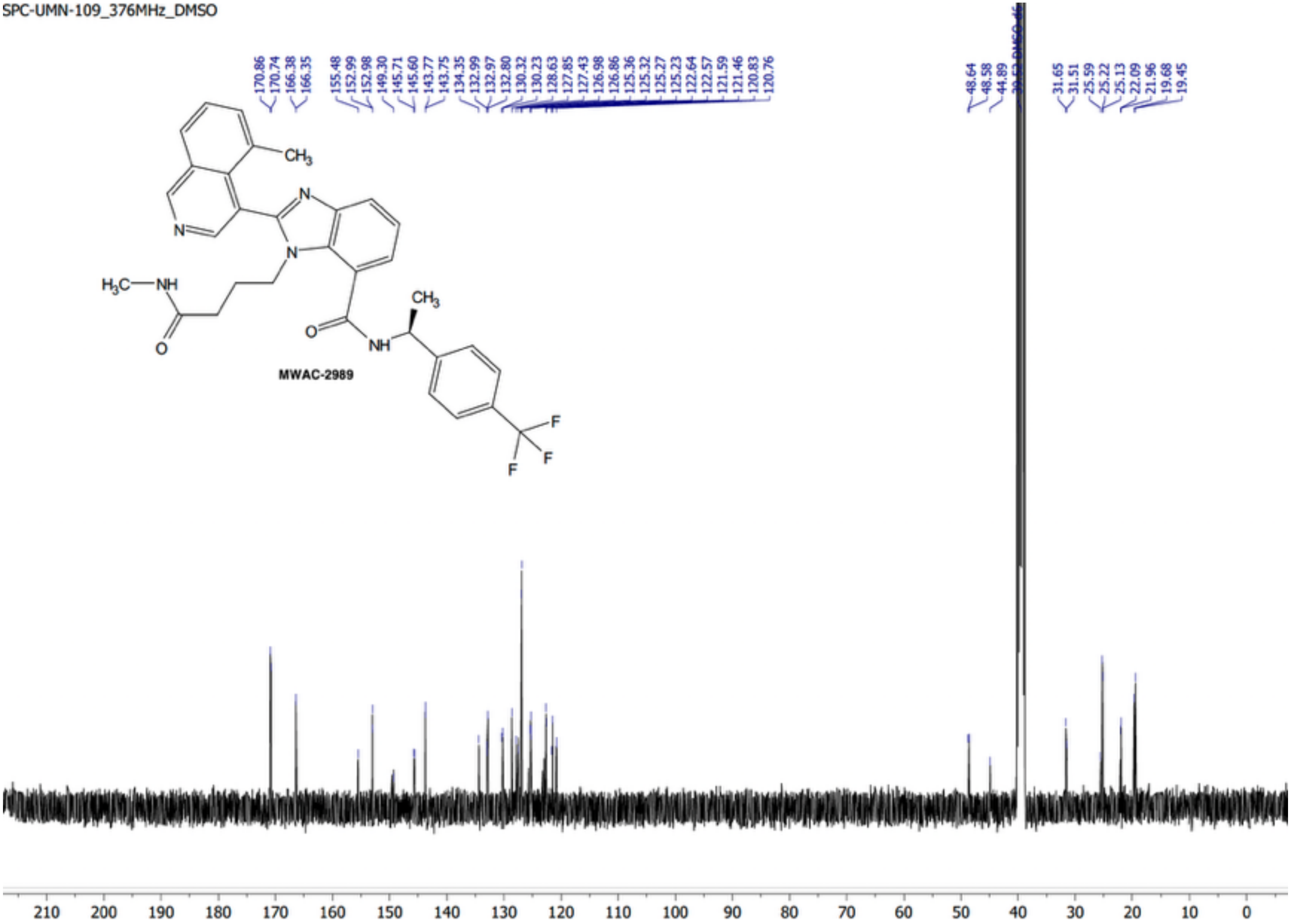

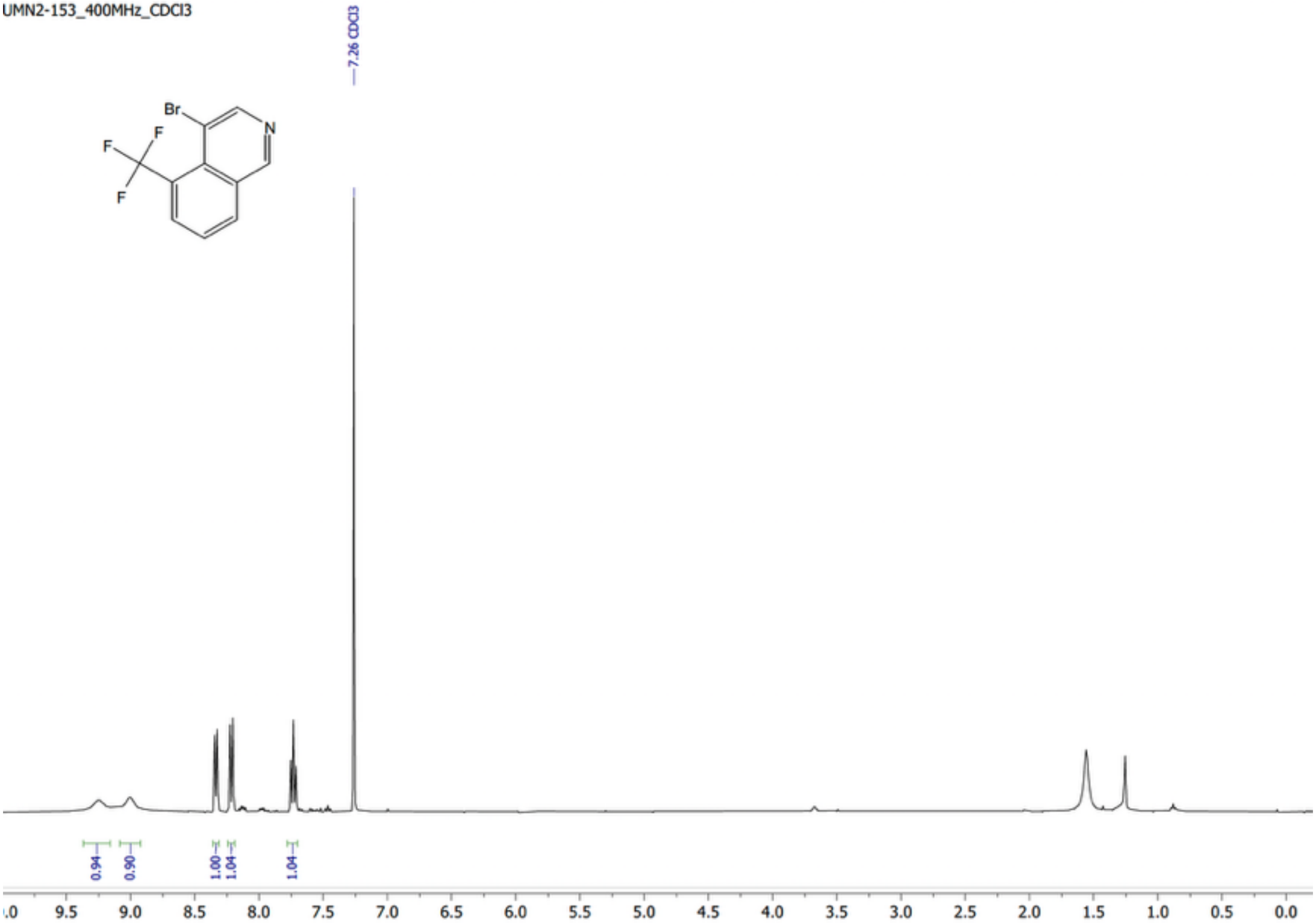

UMN2-153_400MHz_CDCl3
7.26 CDCl3
Br
F
F
F
N
0.94
0.90
1.00
1.04
1.04
.0 9.5 9.0 8.5 8.0 7.5 7.0 6.5 6.0 5.5 5.0 4.5 4.0 3.5 3.0 2.5 2.0 1.5 1.0 0.5 0.0

UMN2-138_400MHz_CDCl3

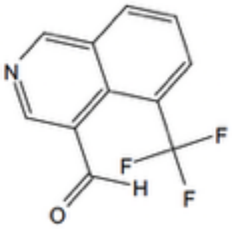


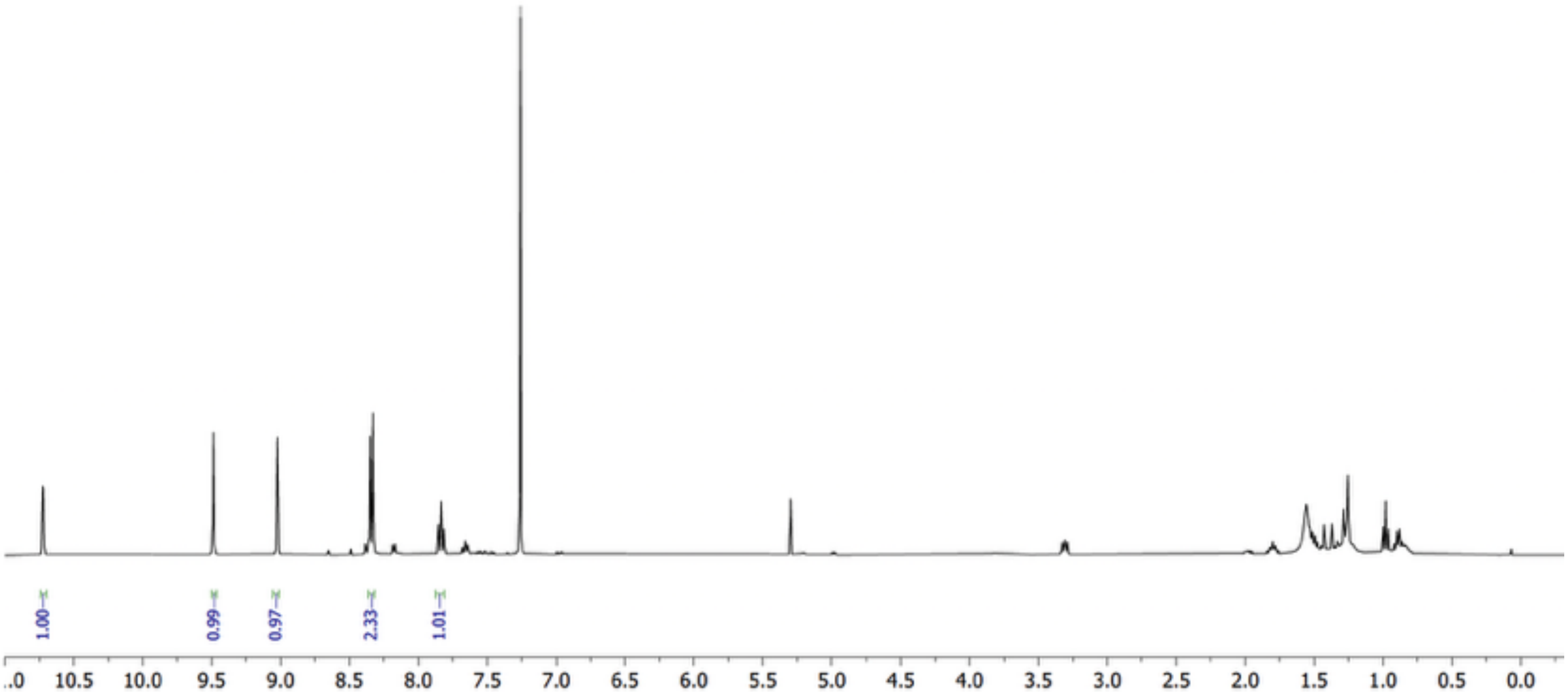

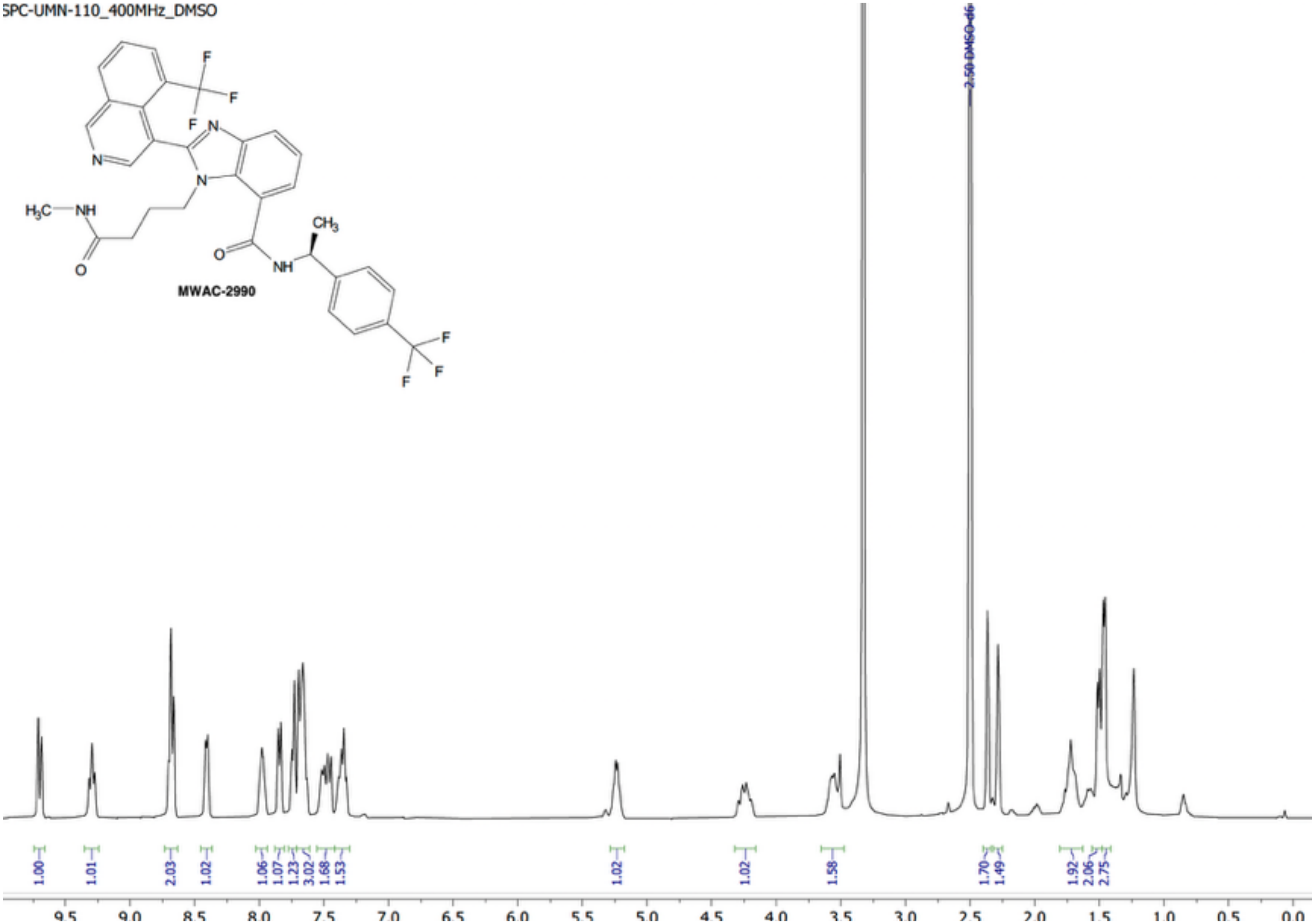

SPC-UMN-110_400MHz_DMSO
F
F
F
N
N
N
$H_3C$
NH
O
O
NH
$CH_3$
F
F
F
MWAC-2990
2.50 DMSO-d6
1.00
1.01
2.03
1.02
1.06
1.07
1.23
3.02
1.68
1.53
1.02
1.02
1.58
1.70
1.49
1.92
2.06
2.75
9.5 9.0 8.5 8.0 7.5 7.0 6.5 6.0 5.5 5.0 4.5 4.0 3.5 3.0 2.5 2.0 1.5 1.0 0.5 0.0

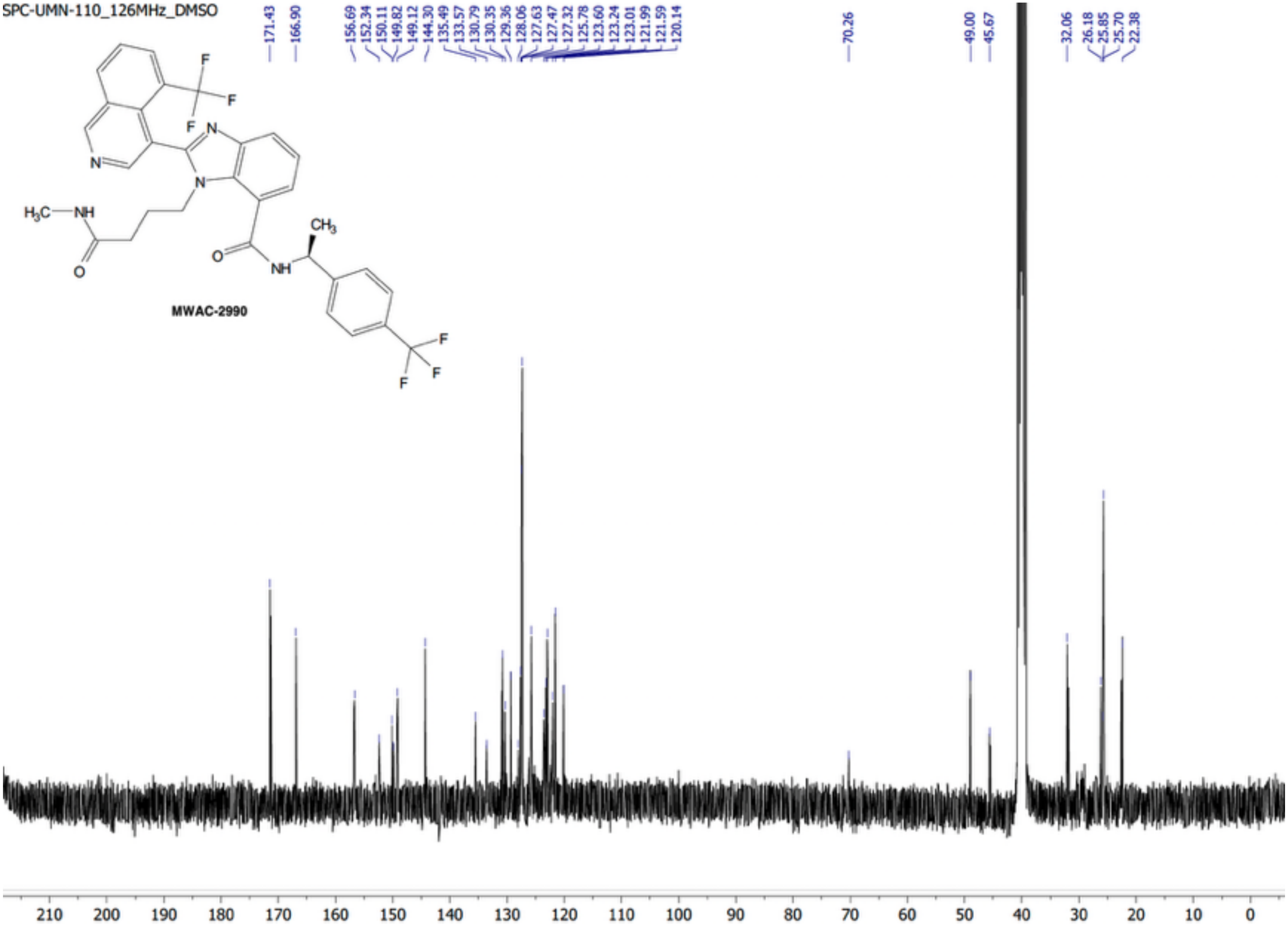

SPC-UMN-110_126MHz_DMSO
171.43
166.90
156.69
152.34
150.11
149.82
149.12
144.30
135.49
133.57
130.79
130.35
129.36
128.06
127.63
127.47
127.32
125.78
123.60
123.24
123.01
121.99
121.59
120.14
70.26
49.00
45.67
32.06
26.18
25.85
25.70
22.38
F
F
F
N
N
N
$H_3C$
NH
O
$CH_3$
O
NH
F
F
F
MWAC-2990
210 200 190 180 170 160 150 140 130 120 110 100 90 80 70 60 50 40 30 20 10 0

SPC-UMN-111_400MHz_DMSO

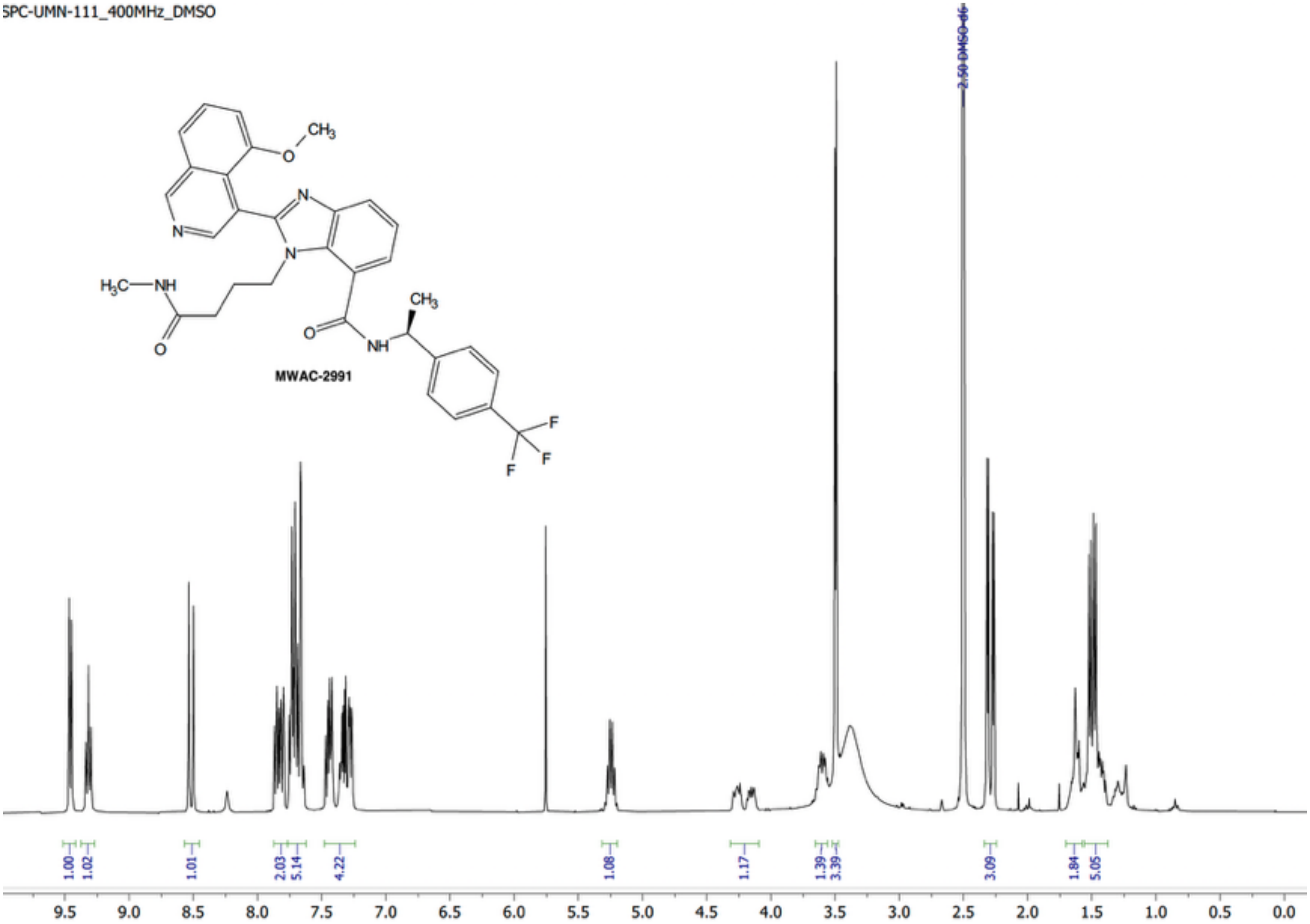

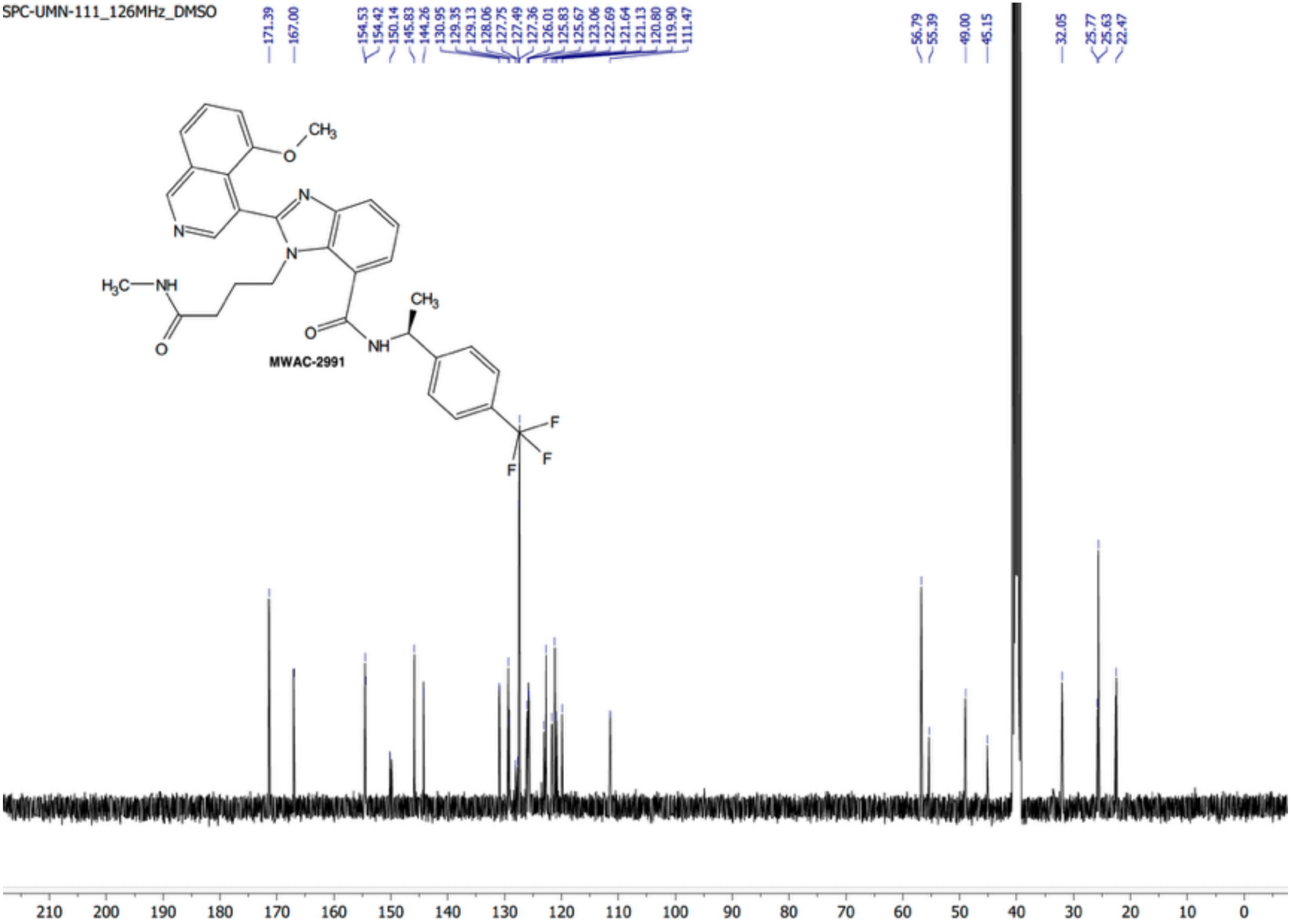

SPC-UMN-111_126MHz_DMSO
171.39
167.00
154.53
154.42
150.14
145.83
144.26
130.95
129.35
129.13
128.06
127.75
127.49
127.36
126.01
125.83
125.67
123.06
122.69
121.64
121.13
120.80
119.90
111.47
56.79
55.39
49.00
45.15
32.05
25.77
25.63
22.47
$CH_3$
O
N
N
N
$H_3C$
NH
O
$CH_3$
O
NH
F
F
F
MWAC-2991
210 200 190 180 170 160 150 140 130 120 110 100 90 80 70 60 50 40 30 20 10 0

SPC-UMN-133_400MHz_DMSO

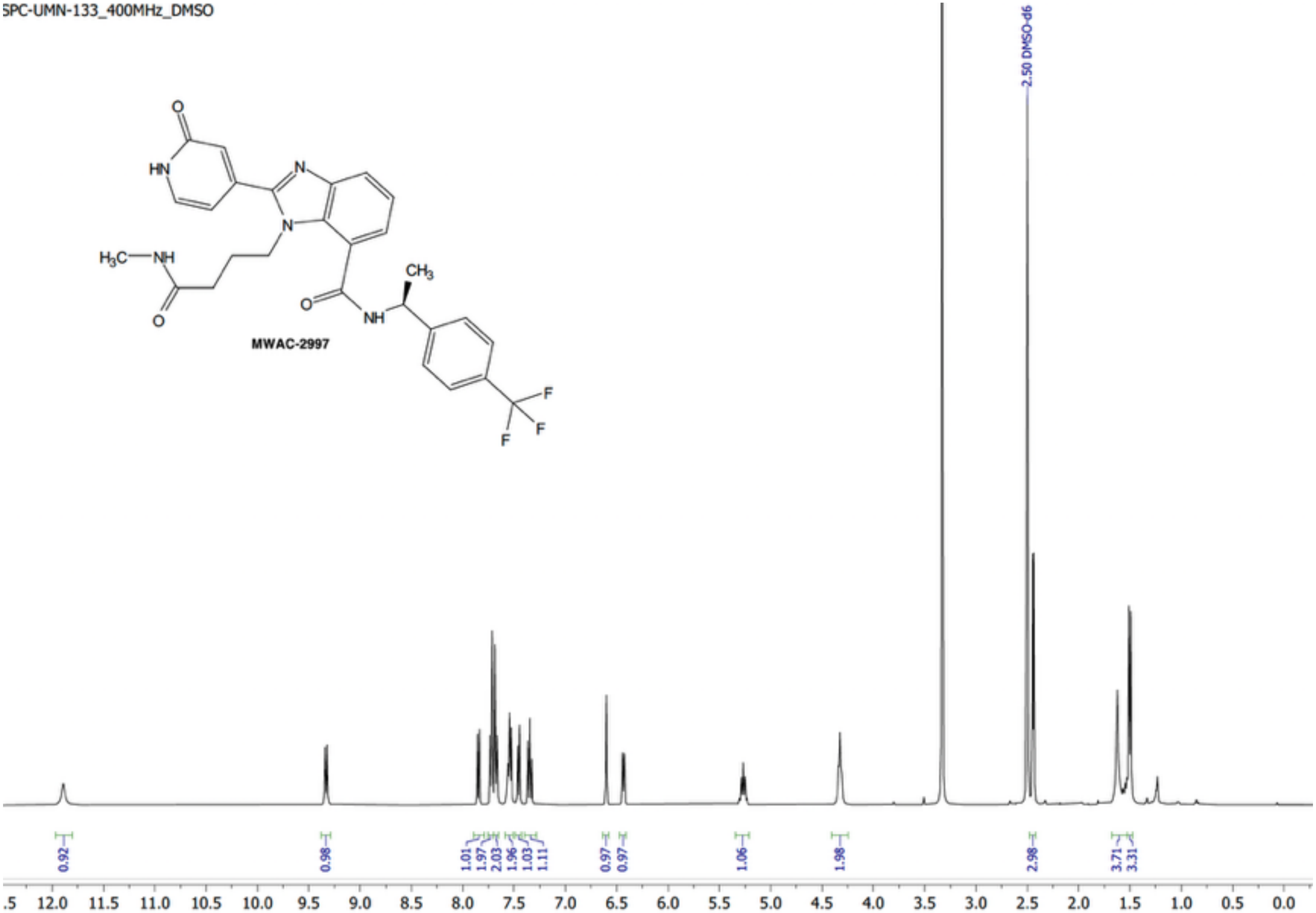

SPC-UMN-133_126MHz_DMSO

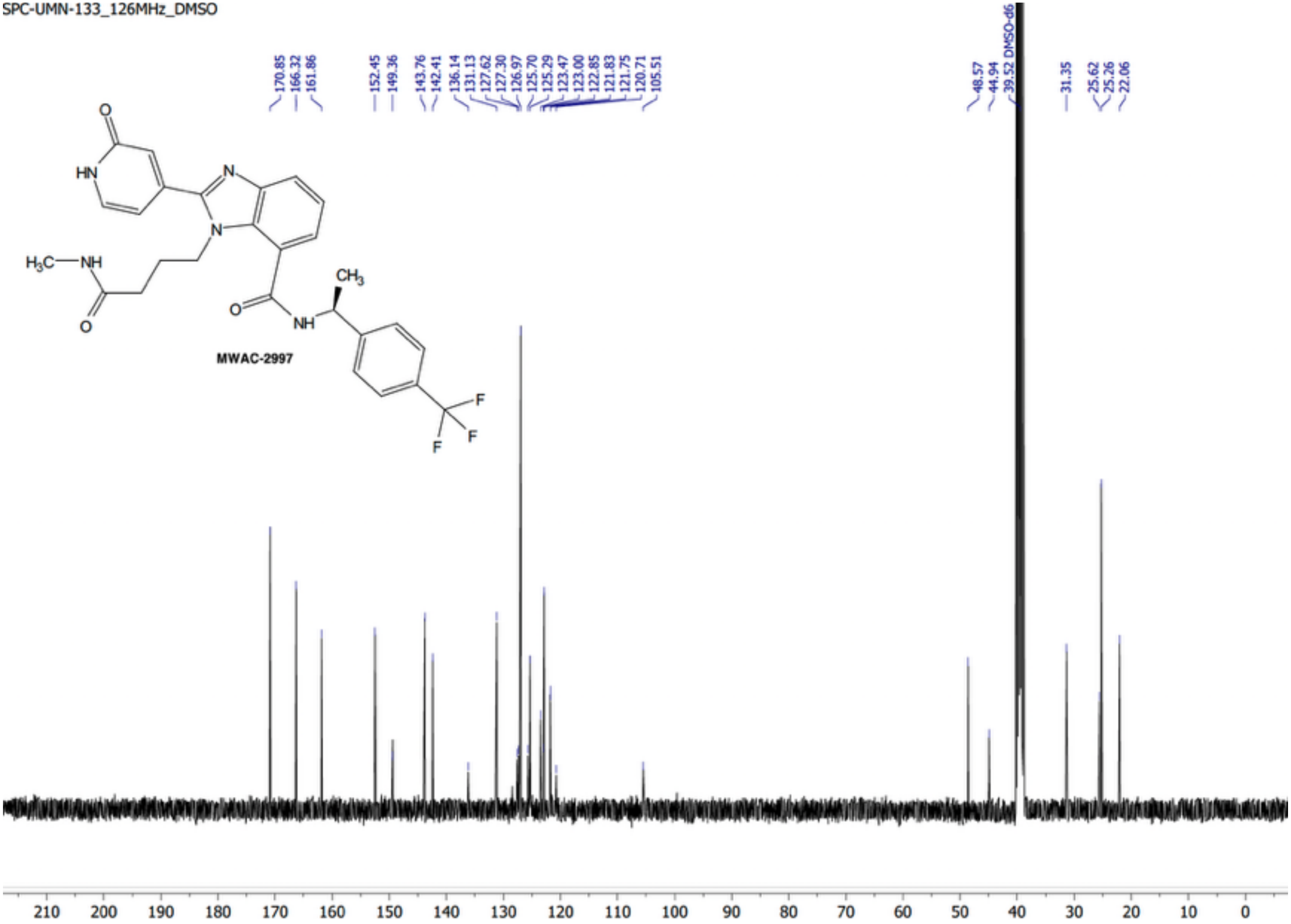

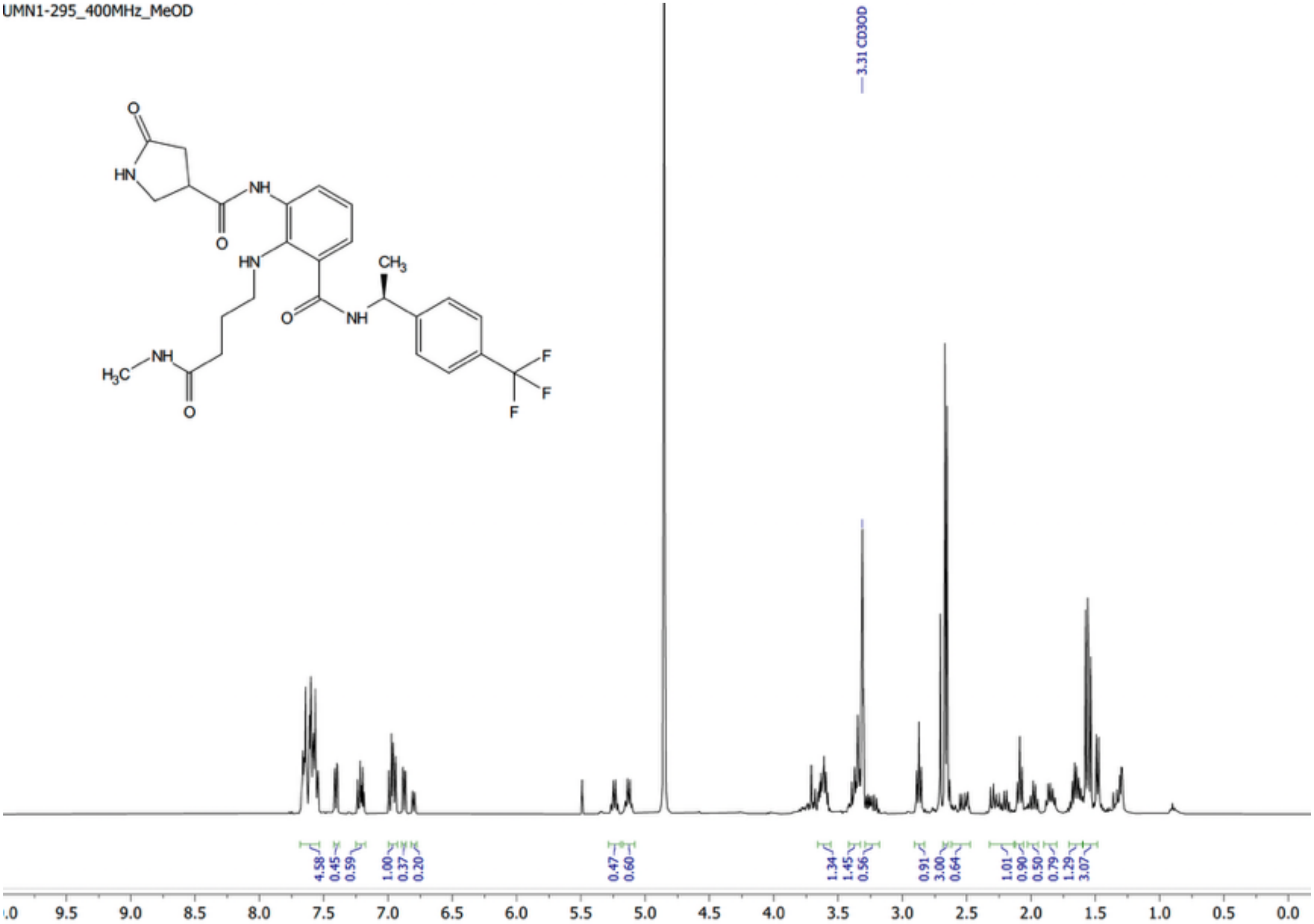

UMN1-295_400MHz_MeOD
3.31 CD3OD
O
HN
NH
O
HN
$CH_3$
O
NH
NH
$H_3C$
O
F
F
F
4.58
0.45
0.59
1.00
0.37
0.20
0.47
0.60
1.34
1.45
0.56
0.91
3.00
0.64
1.01
0.90
0.50
0.79
1.29
3.07
9.5
9.0
8.5
8.0
7.5
7.0
6.5
6.0
5.5
5.0
4.5
4.0
3.5
3.0
2.5
2.0
1.5
1.0
0.5
0.0

SPC-UMN-130_400MHz_DMSO

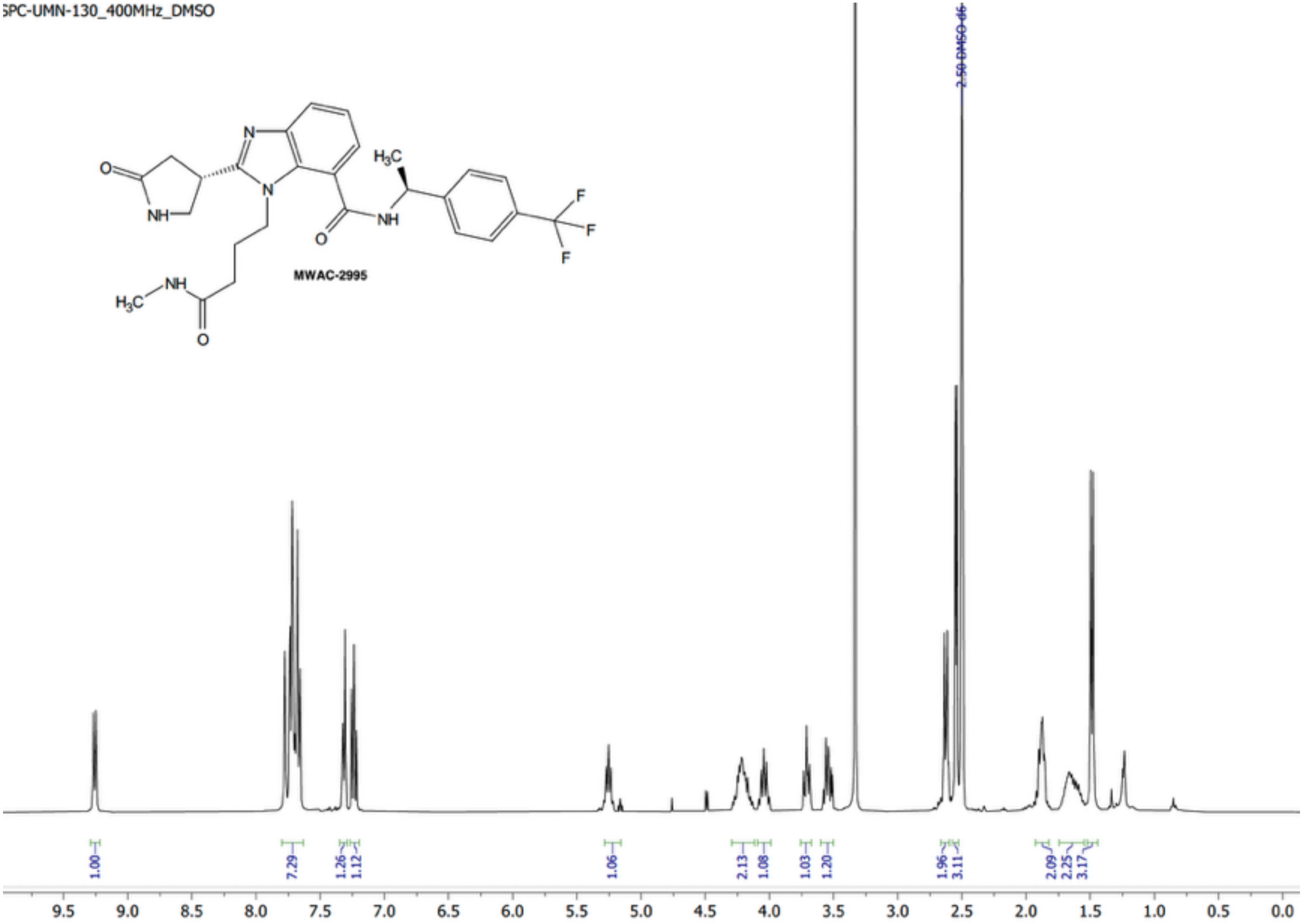

SPC-UMN-130_126MHz_DMSO

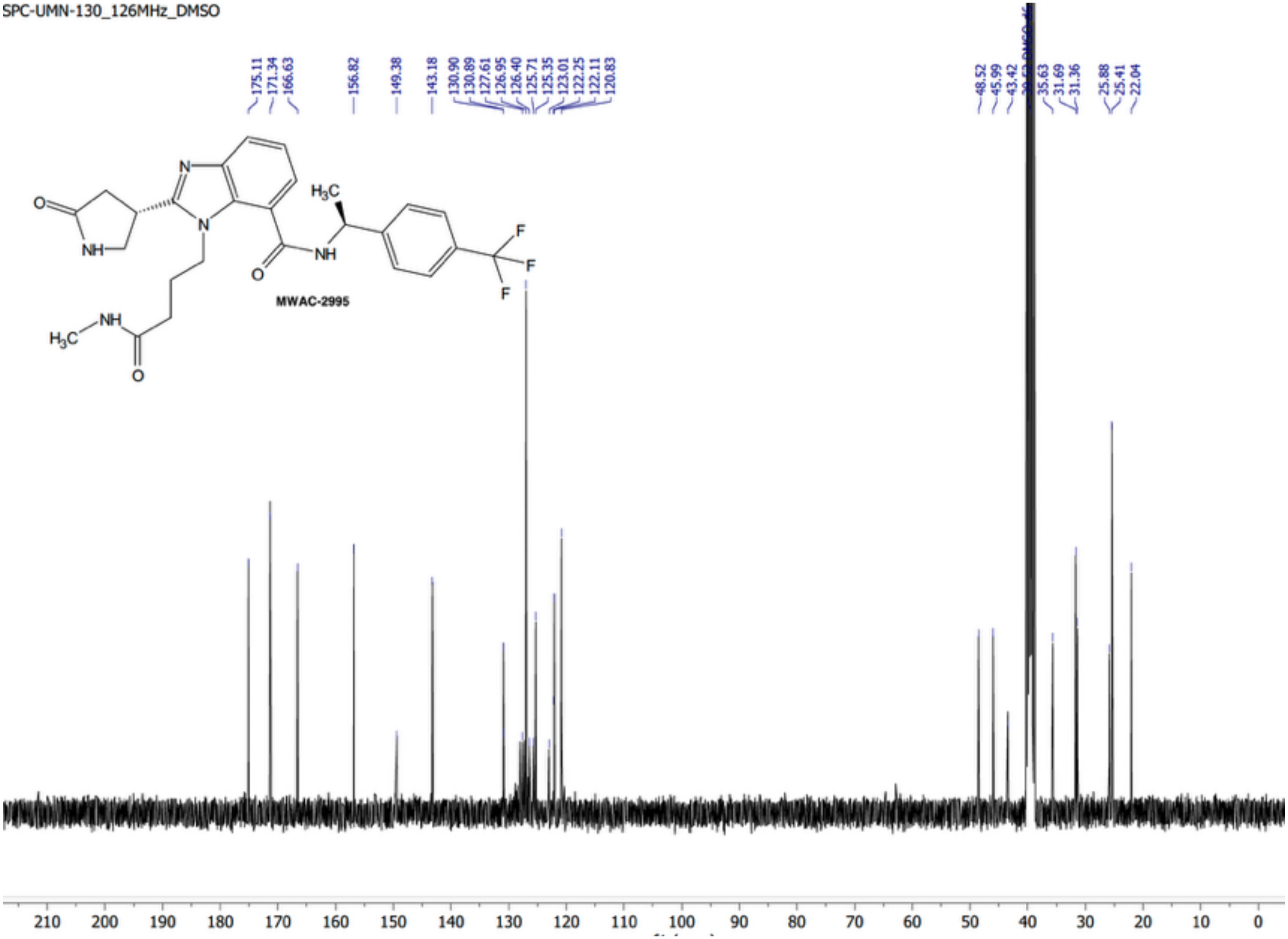

SPC-UMN-131_400MHz_DMSO

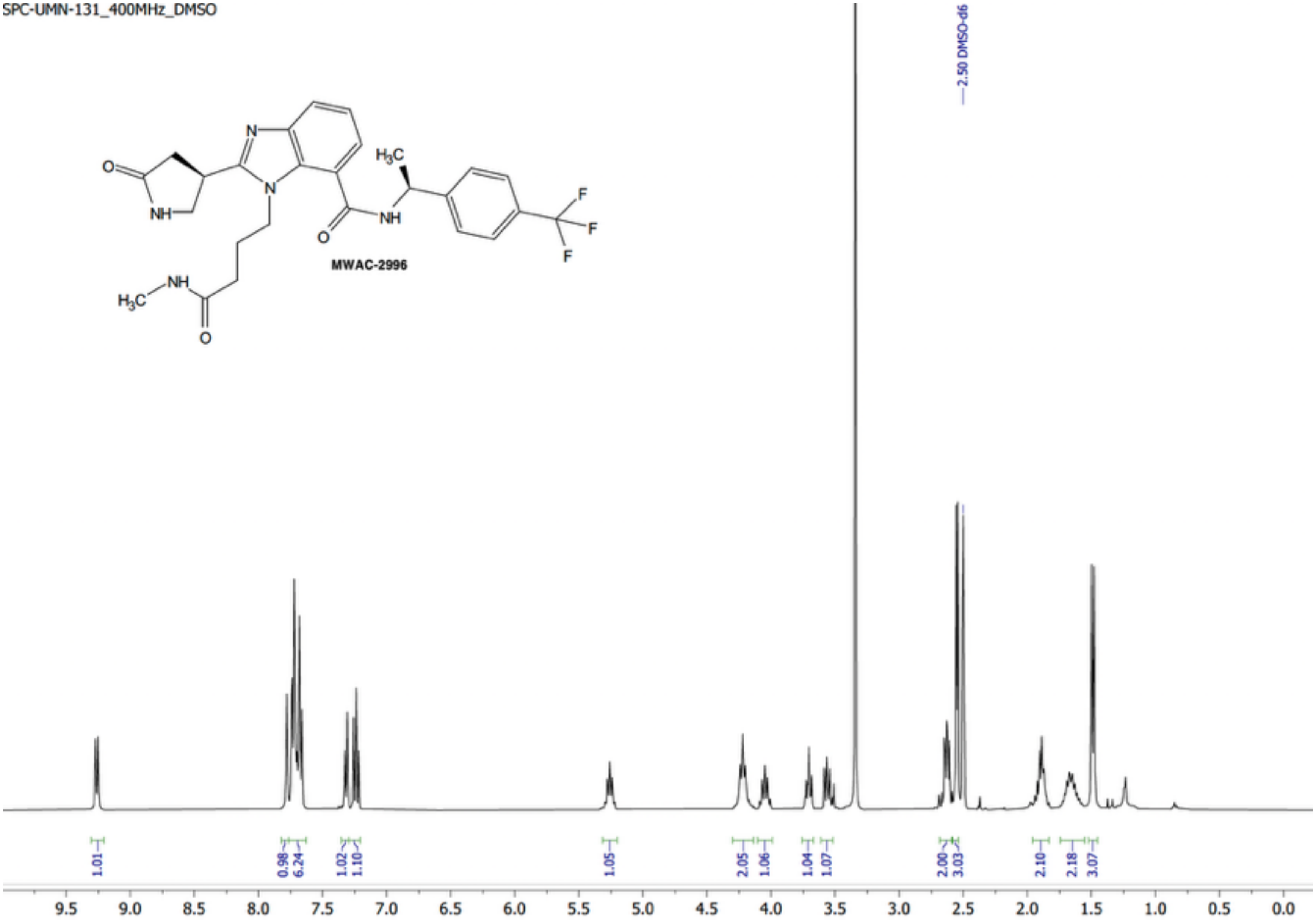

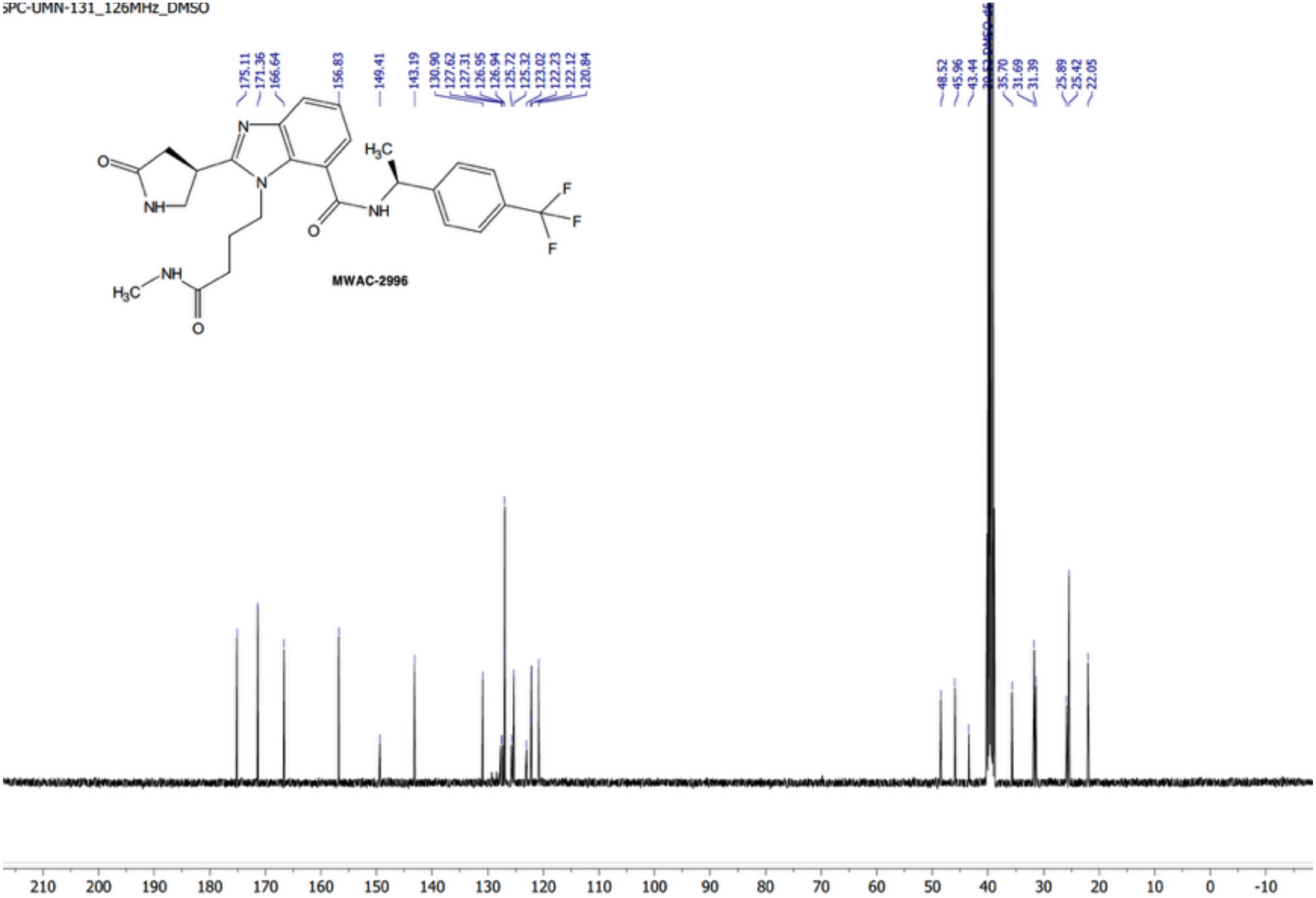

SPC-UMN-131_126MHz_DMSO
175.11
171.36
166.64
156.83
149.41
143.19
130.90
127.62
127.31
126.95
126.94
125.72
125.32
123.02
122.23
122.12
120.84
48.52
45.96
43.44
39.52 DMSO-d6
35.70
31.69
31.39
25.89
25.42
22.05
O
NH
N
N
$H_3C$
O
NH
F
F
F
NH
$H_3C$
O
MWAC-2996
210 200 190 180 170 160 150 140 130 120 110 100 90 80 70 60 50 40 30 20 10 0 -10

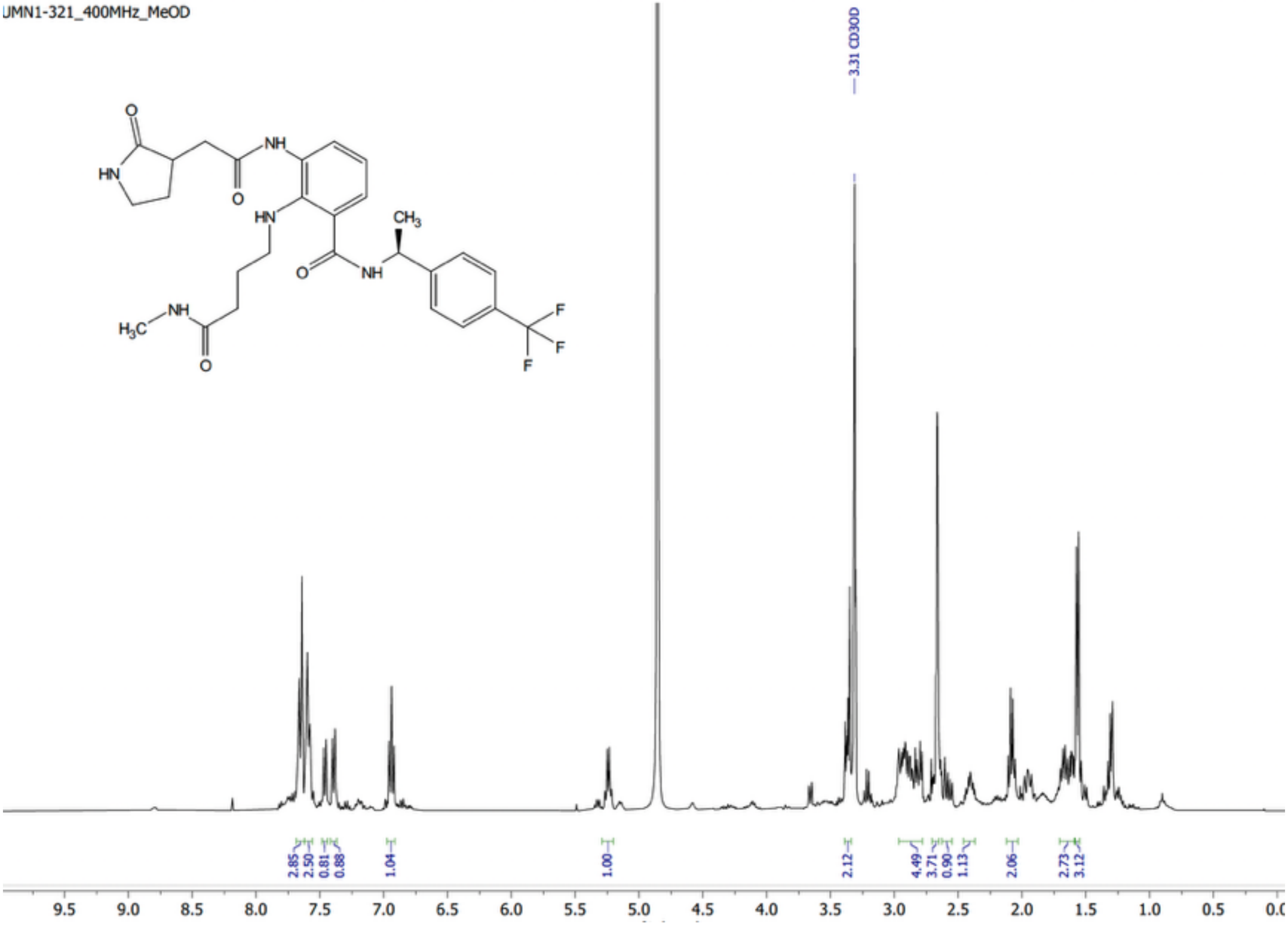

[illegible]JMN1-321_400MHz_MeOD
3.31 CD3OD
O
HN
NH
O
HN
$CH_3$
O
NH
NH
$H_3C$
O
F
F
F
2.85
2.50
0.81
0.88
1.04
1.00
2.12
4.49
3.71
0.90
1.13
2.06
2.73
3.12
9.5 9.0 8.5 8.0 7.5 7.0 6.5 6.0 5.5 5.0 4.5 4.0 3.5 3.0 2.5 2.0 1.5 1.0 0.5 0.0

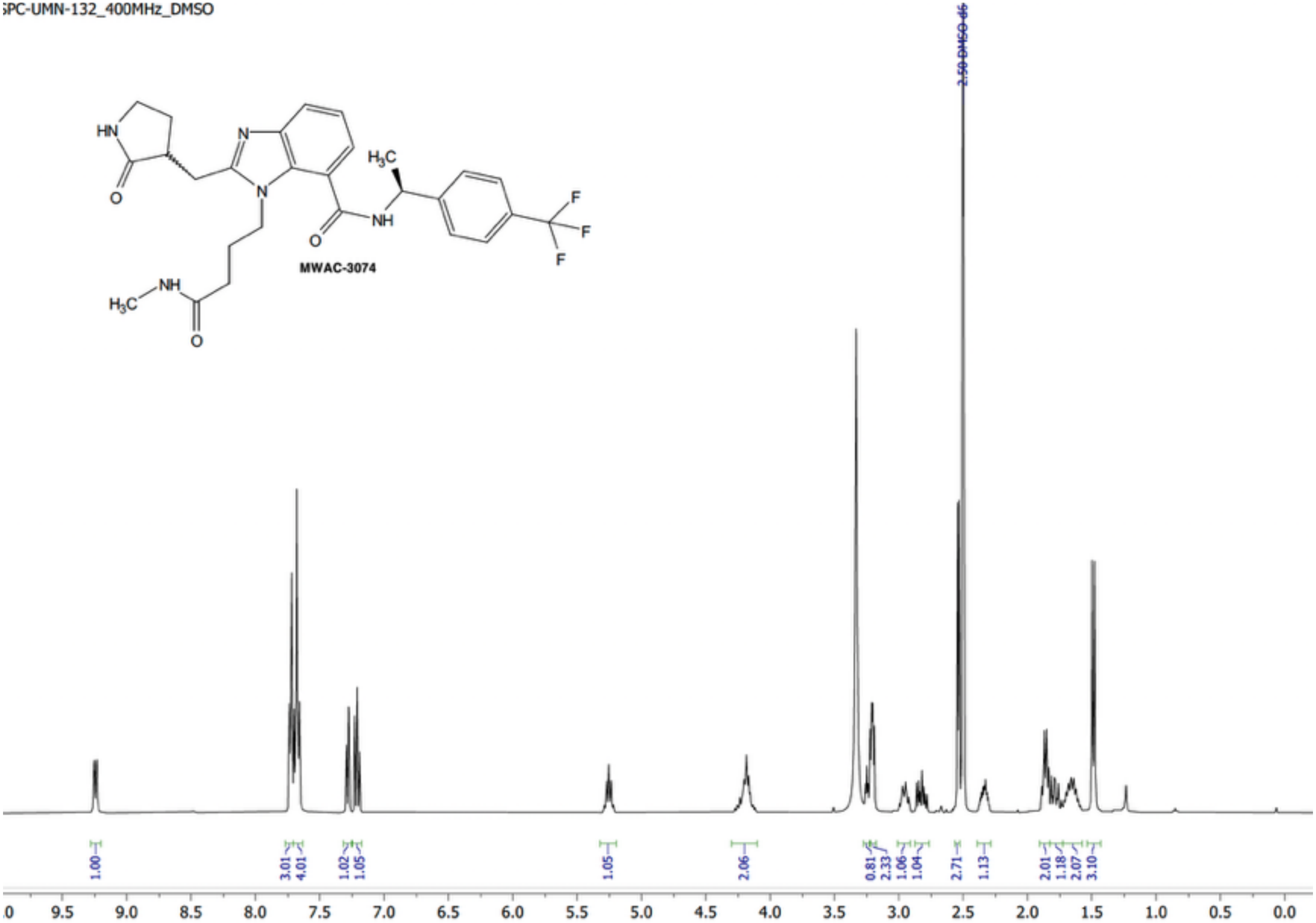

SPC-UMN-132_400MHz_DMSO
HN
O
N
N
O
NH
$H_3C$
F
F
F
NH
$H_3C$
O
MWAC-3074
2.50 DMSO-d6
1.00
3.01
4.01
1.02
1.05
1.05
2.06
0.81
2.33
1.06
1.04
2.71
1.13
2.01
1.18
2.07
3.10
.0 9.5 9.0 8.5 8.0 7.5 7.0 6.5 6.0 5.5 5.0 4.5 4.0 3.5 3.0 2.5 2.0 1.5 1.0 0.5 0.0

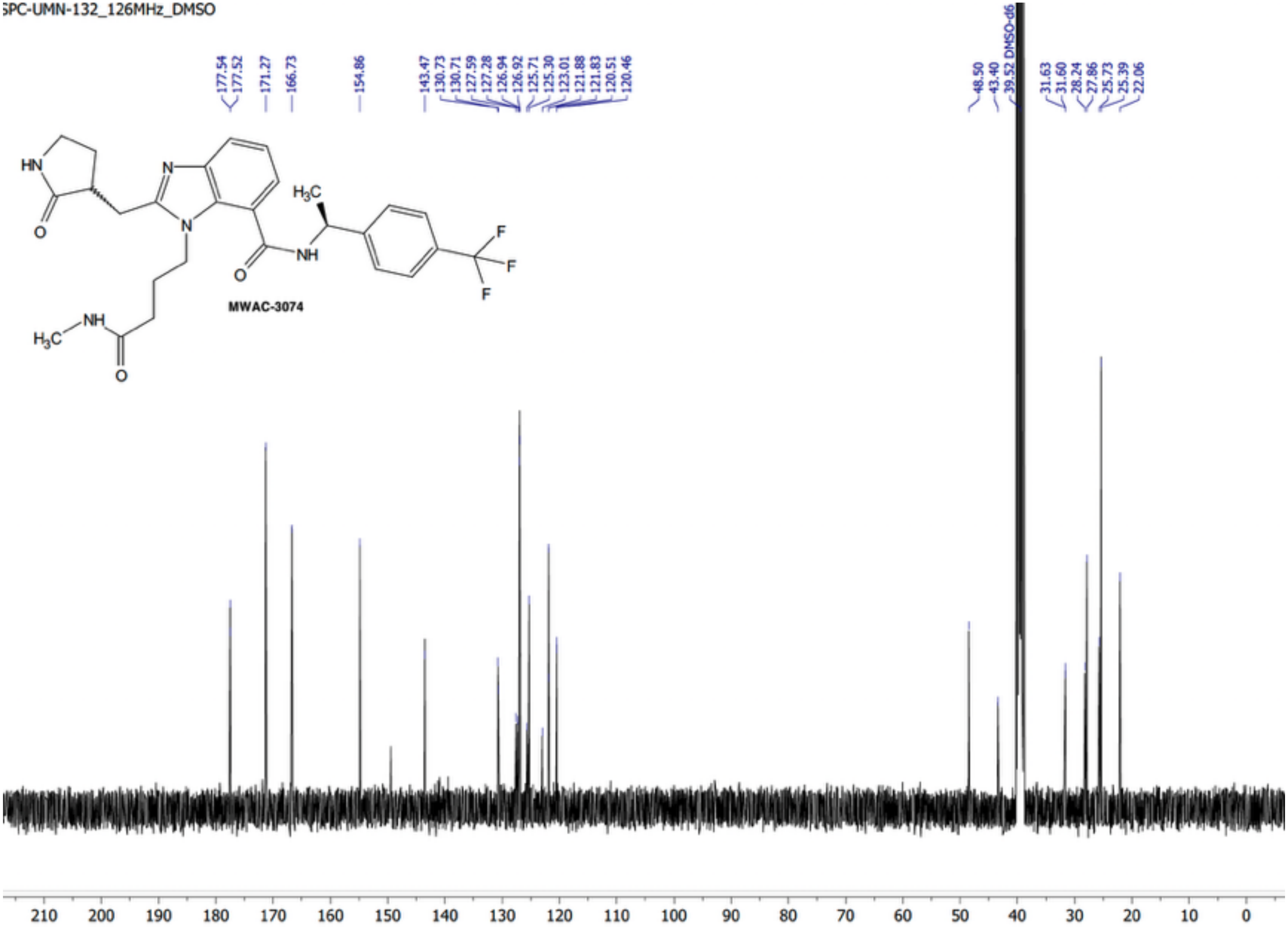

SPC-UMN-132_126MHz_DMSO
177.54
177.52
171.27
166.73
154.86
143.47
130.73
130.71
127.59
127.28
126.94
126.92
125.71
125.30
123.01
121.88
121.83
120.51
120.46
48.50
43.40
39.52 DMSO-d6
31.63
31.60
28.24
27.86
25.73
25.39
22.06
HN
O
N
N
$H_3C$
O
NH
F
F
F
NH
$H_3C$
O
MWAC-3074
210 200 190 180 170 160 150 140 130 120 110 100 90 80 70 60 50 40 30 20 10 0

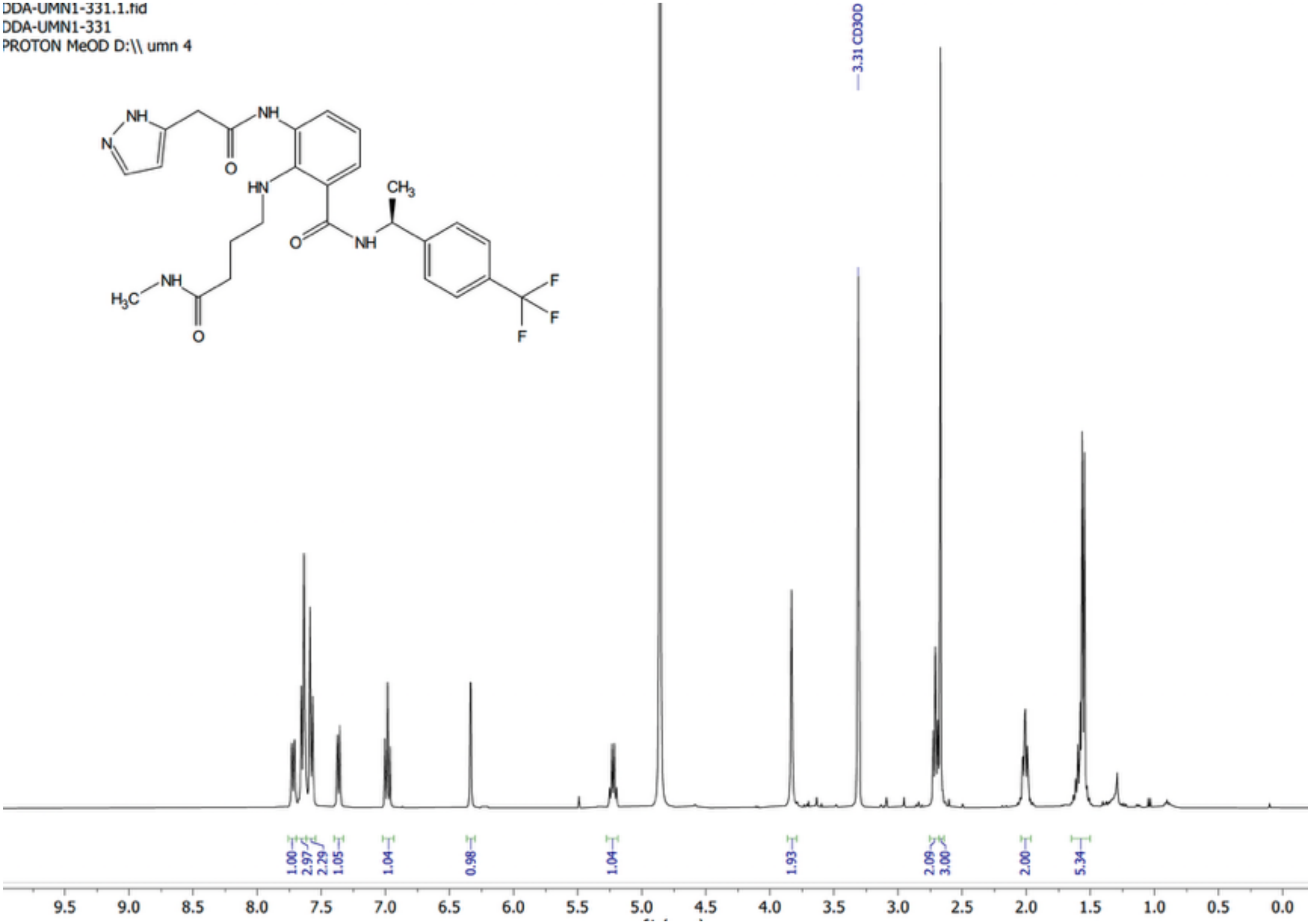

DDA-UMN1-331.1.fid
DDA-UMN1-331
PROTON MeOD D:\\ umn 4
3.31 CD3OD
NH
N
O
NH
HN
$CH_3$
O
NH
NH
$H_3C$
O
F
F
F
1.00
2.97
2.29
1.05
1.04
0.98
1.04
1.93
2.09
3.00
2.00
5.34
9.5 9.0 8.5 8.0 7.5 7.0 6.5 6.0 5.5 5.0 4.5 4.0 3.5 3.0 2.5 2.0 1.5 1.0 0.5 0.0

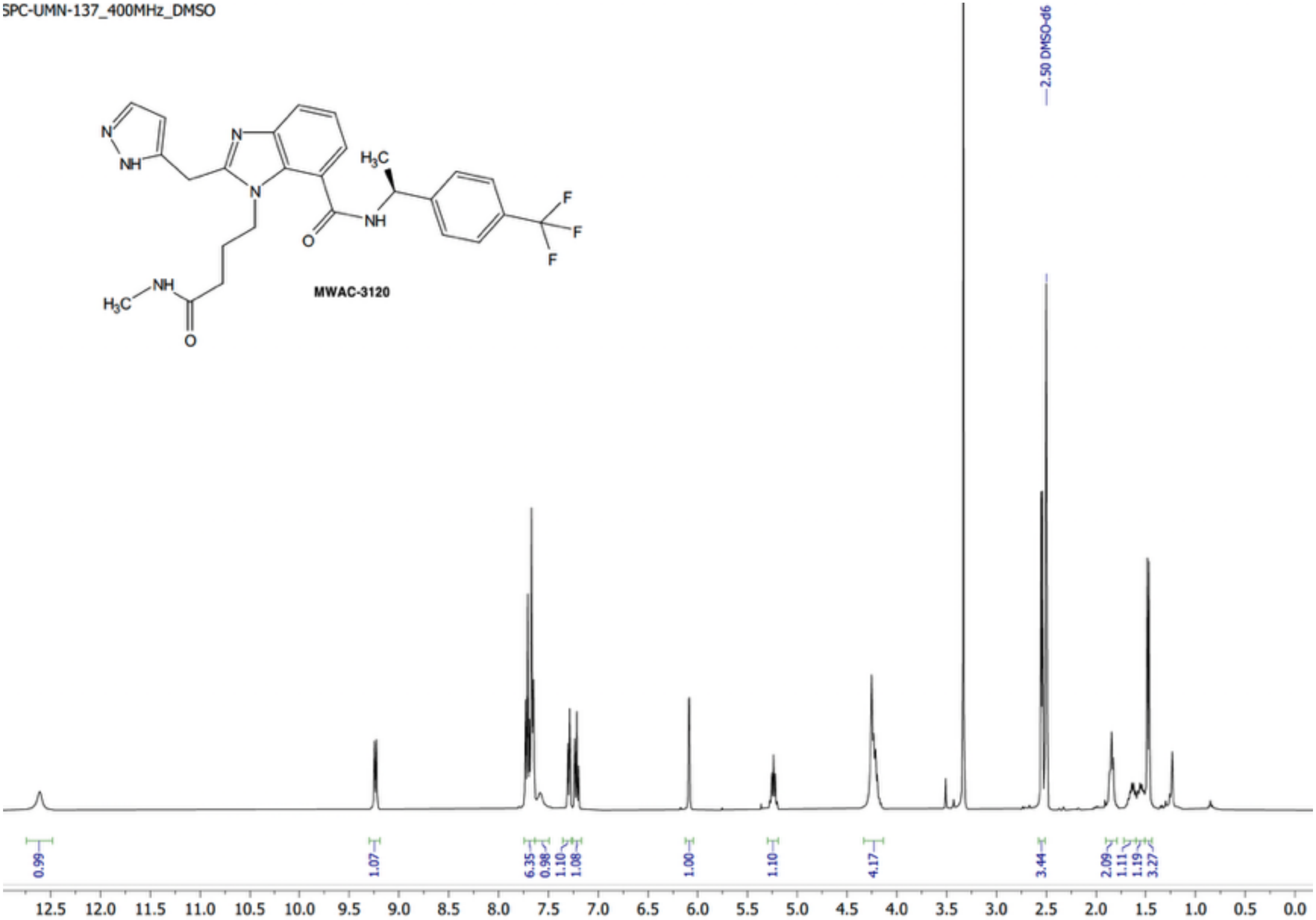

SPC-UMN-137_400MHz_DMSO
N
NH
N
N
$H_3C$
O
NH
F
F
F
NH
$H_3C$
O
MWAC-3120
2.50 DMSO-d6
0.99
1.07
6.35
0.98
1.10
1.08
1.00
1.10
4.17
3.44
2.09
1.11
1.19
3.27
12.5 12.0 11.5 11.0 10.5 10.0 9.5 9.0 8.5 8.0 7.5 7.0 6.5 6.0 5.5 5.0 4.5 4.0 3.5 3.0 2.5 2.0 1.5 1.0 0.5 0.0

SPC-UMN-137_126MHz_DMSO

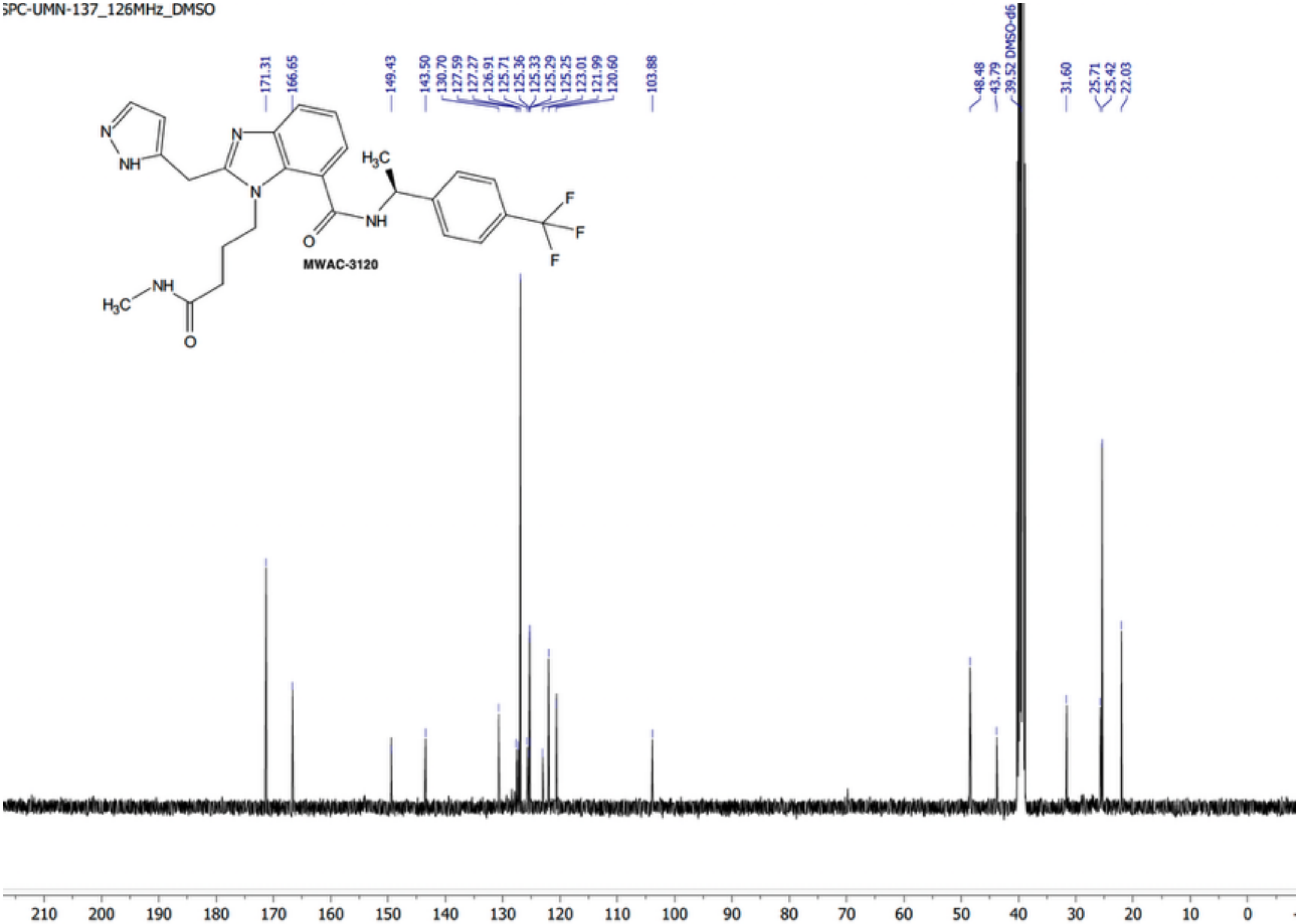

DDA-UMN1-338.1.fid
DDA-UMN1-338
PROTON MeOD D:\\ umn 26

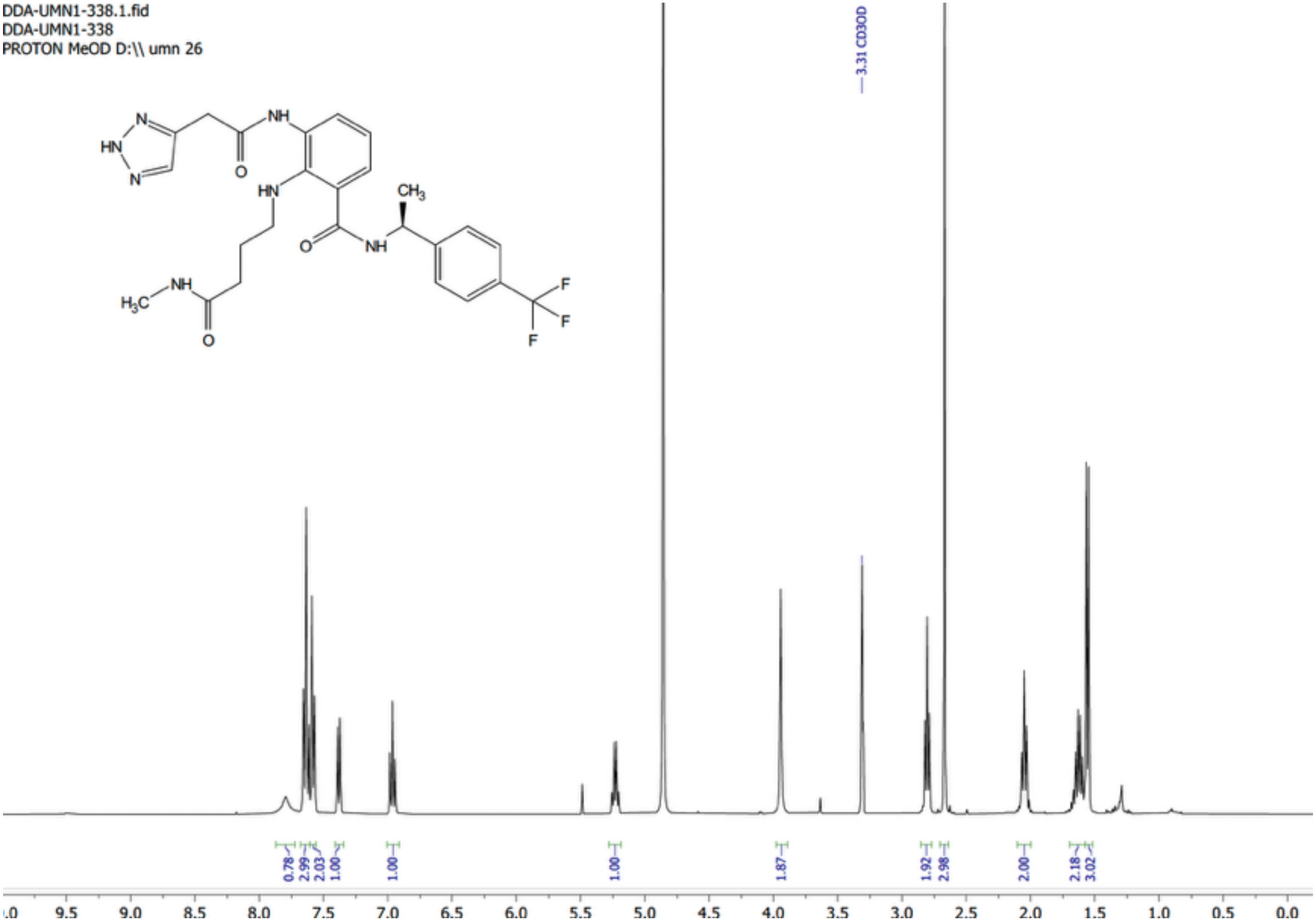

SPC-UMN-138_400MHz_DMSO

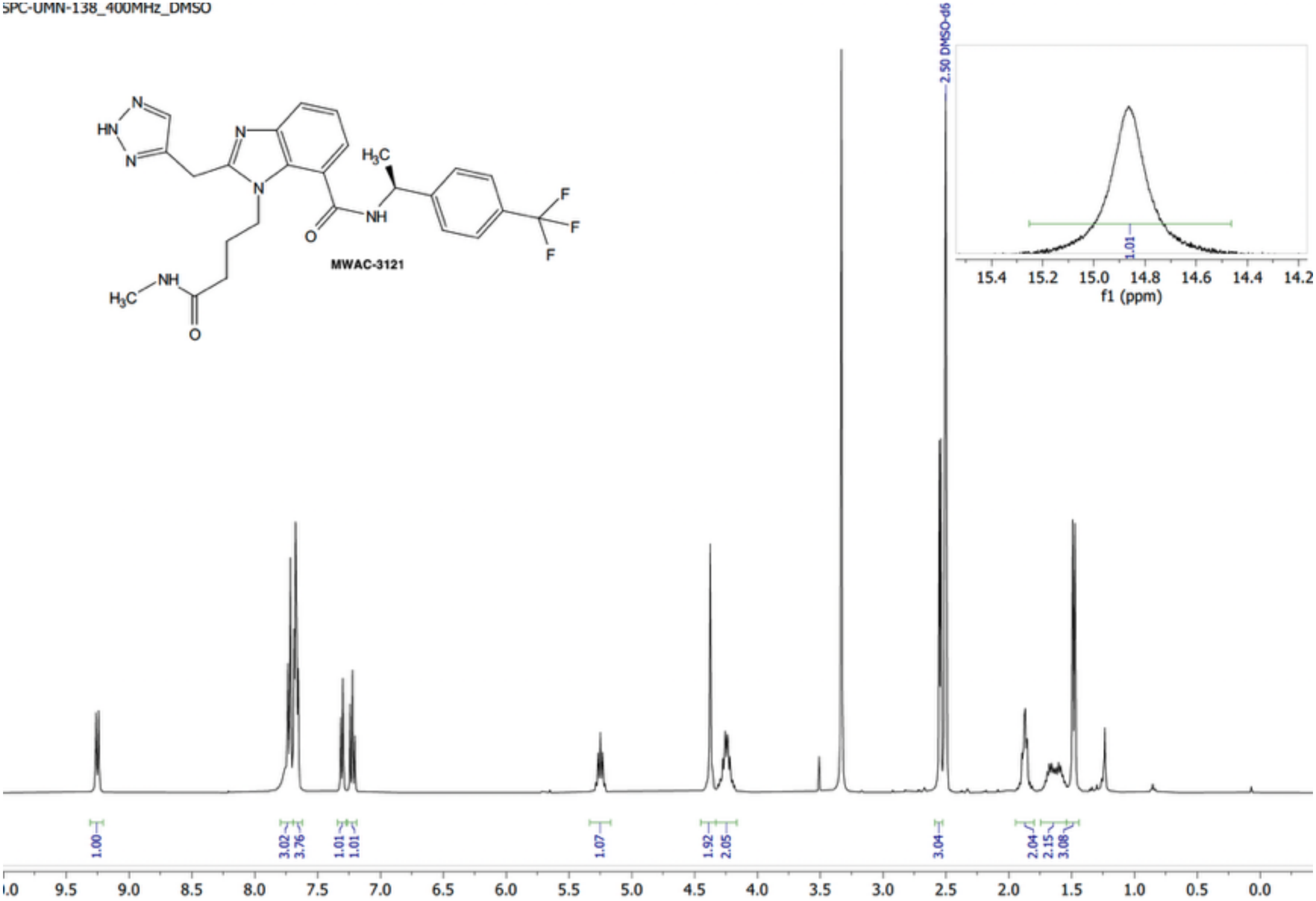

SPC-UMN-138_126MHz_DMSO

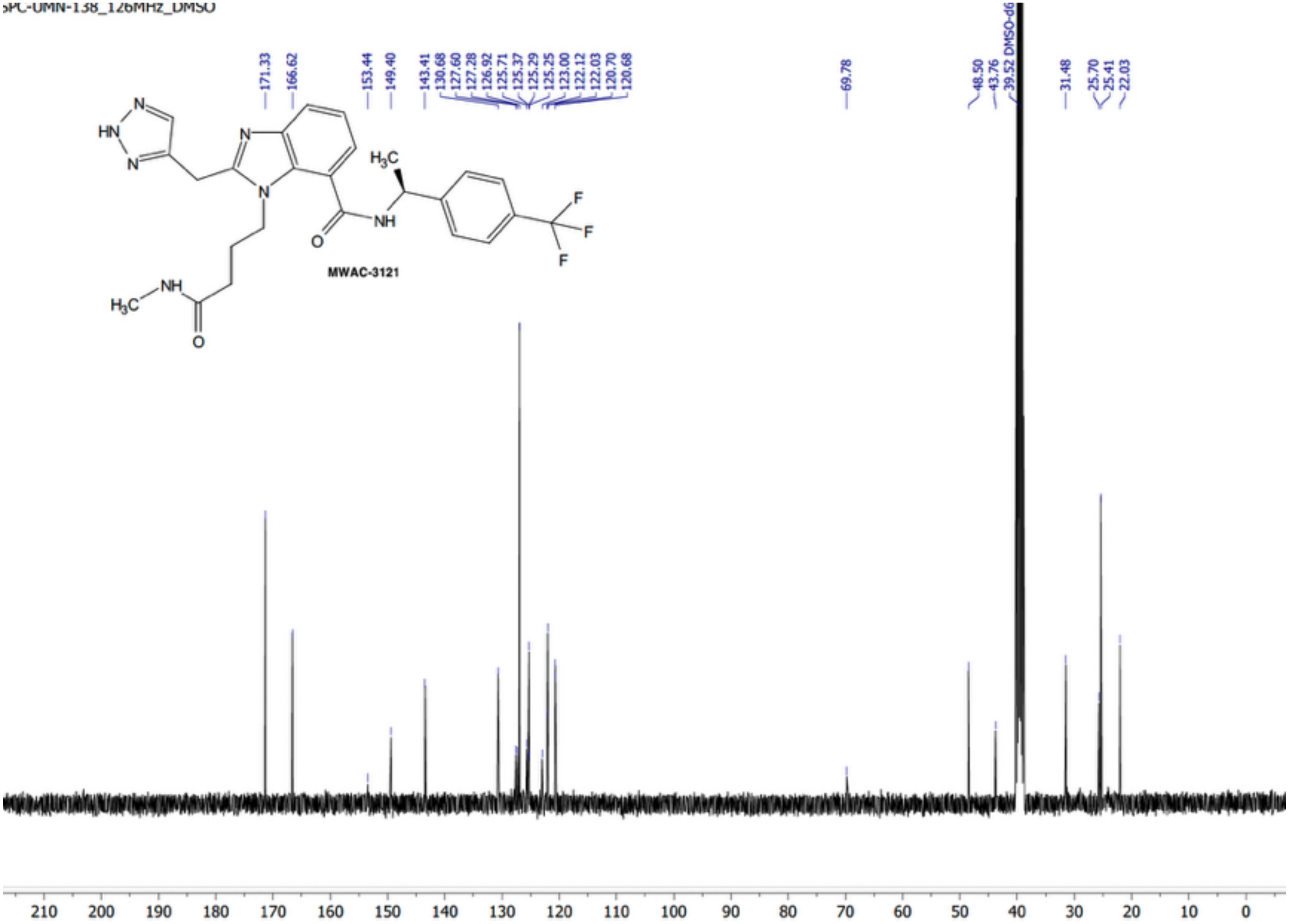

UMN2-266_400MHz_CDCl3

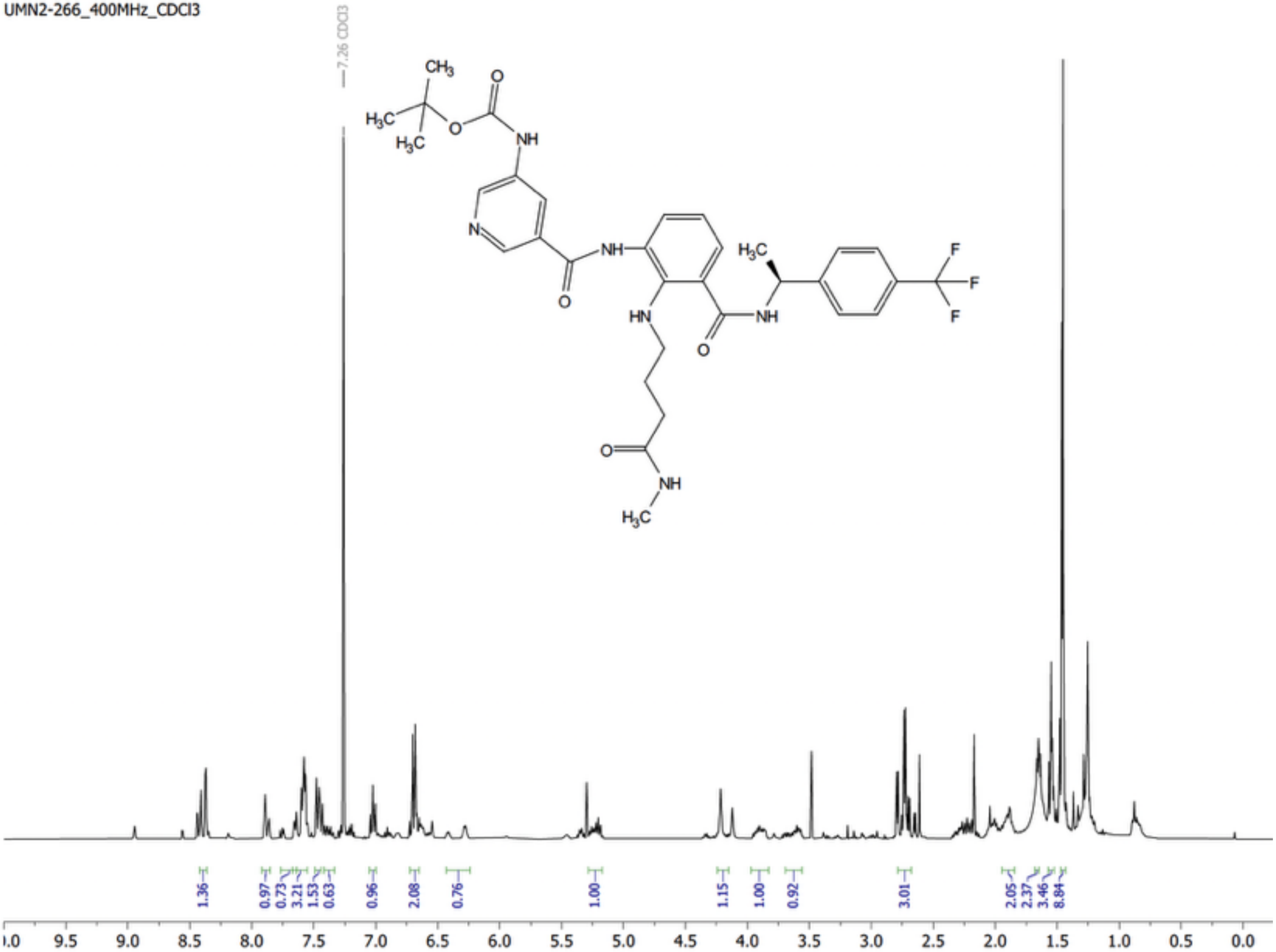

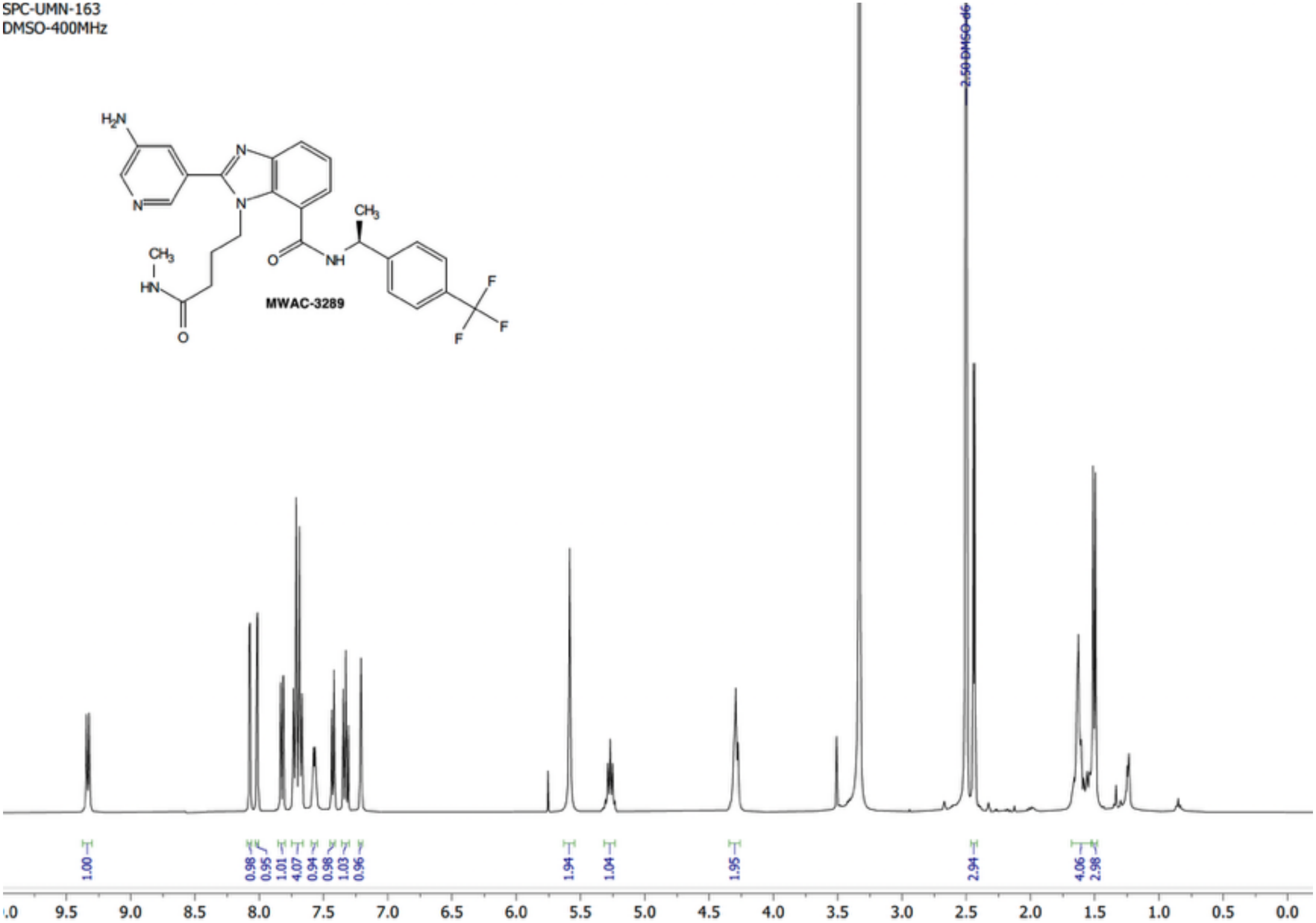

SPC-UMN-163
DMSO-400MHz
$H_2N$
N
N
N
$CH_3$
O
NH
$CH_3$
HN
O
F
F
F
MWAC-3289
2.50 DMSO-d6
1.00
0.98
0.95
1.01
4.07
0.94
0.98
1.03
0.96
1.94
1.04
1.95
2.94
4.06
2.98
.0 9.5 9.0 8.5 8.0 7.5 7.0 6.5 6.0 5.5 5.0 4.5 4.0 3.5 3.0 2.5 2.0 1.5 1.0 0.5 0.0

SPC-UMN-163
DMSO-126MHz

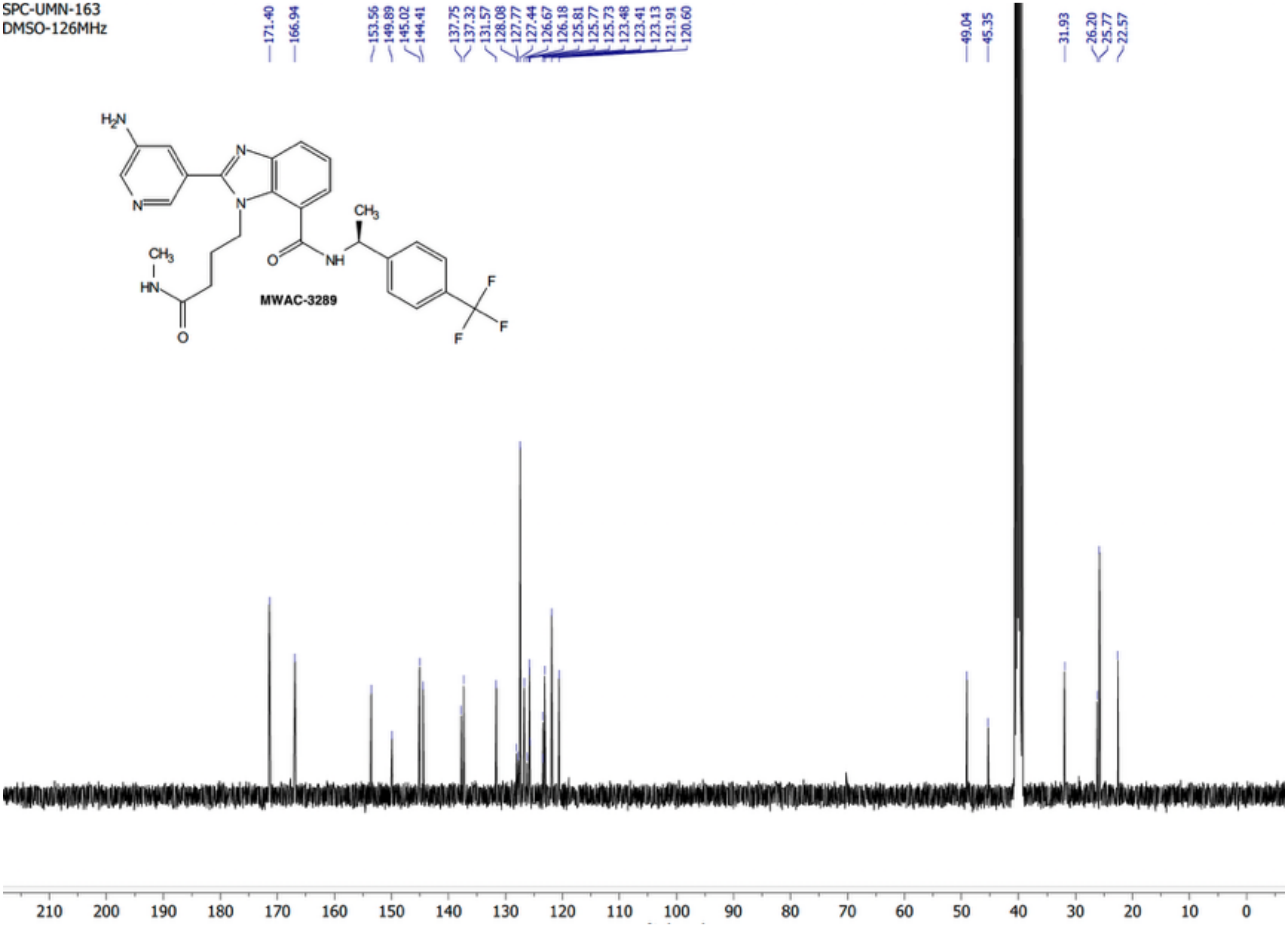

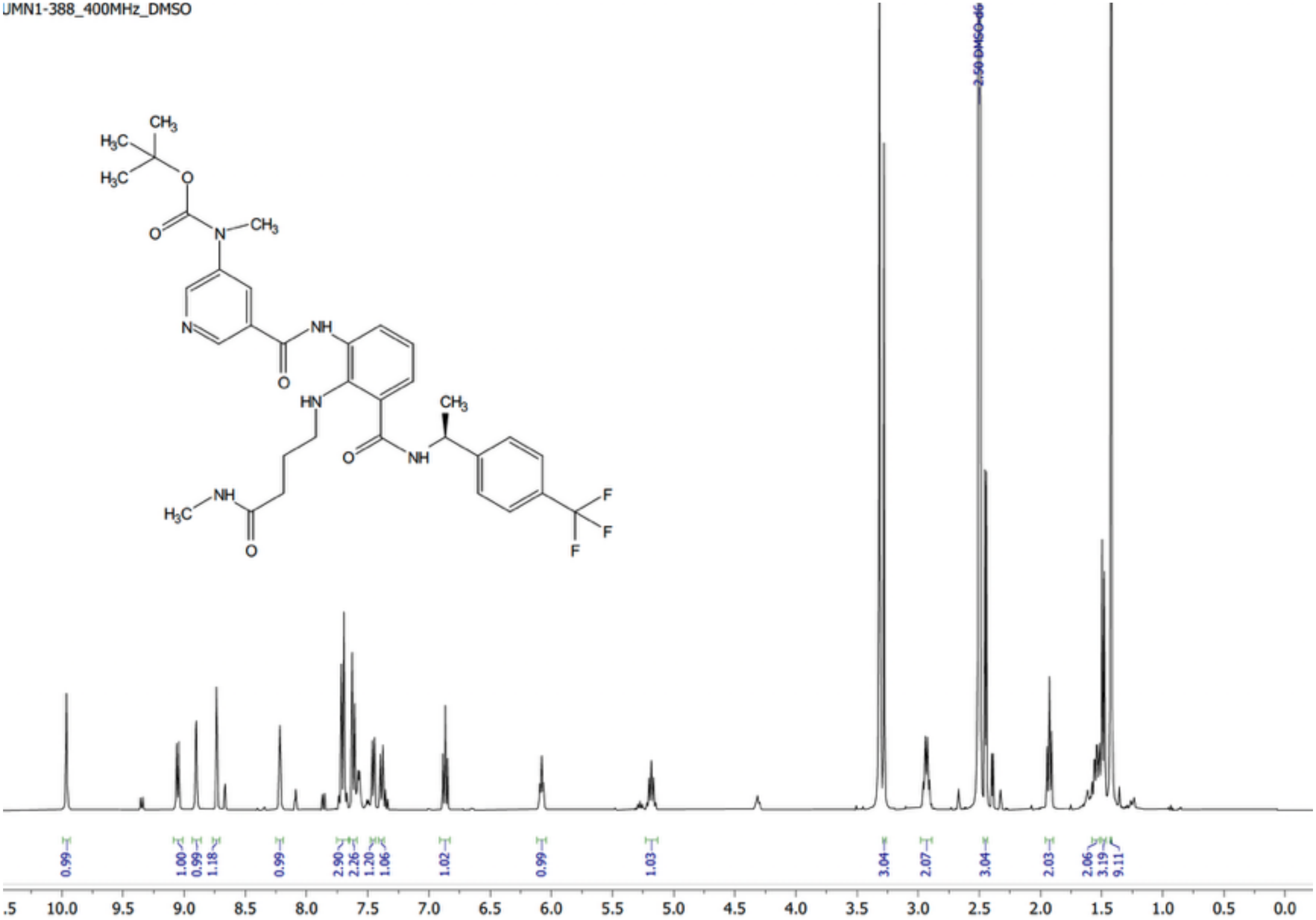

UMN1-388_400MHz_DMSO
2.50 DMSO-d6
$CH_3$
$H_3C$
$H_3C$
O
O
N
$CH_3$
N
NH
O
HN
$CH_3$
O
NH
NH
$H_3C$
O
F
F
F
0.99
1.00
0.99
1.18
0.99
2.90
2.26
1.20
1.06
1.02
0.99
1.03
3.04
2.07
3.04
2.03
2.06
3.19
9.11
.5 10.0 9.5 9.0 8.5 8.0 7.5 7.0 6.5 6.0 5.5 5.0 4.5 4.0 3.5 3.0 2.5 2.0 1.5 1.0 0.5 0.0

SPC-UMN-164_400MHz_DMSO

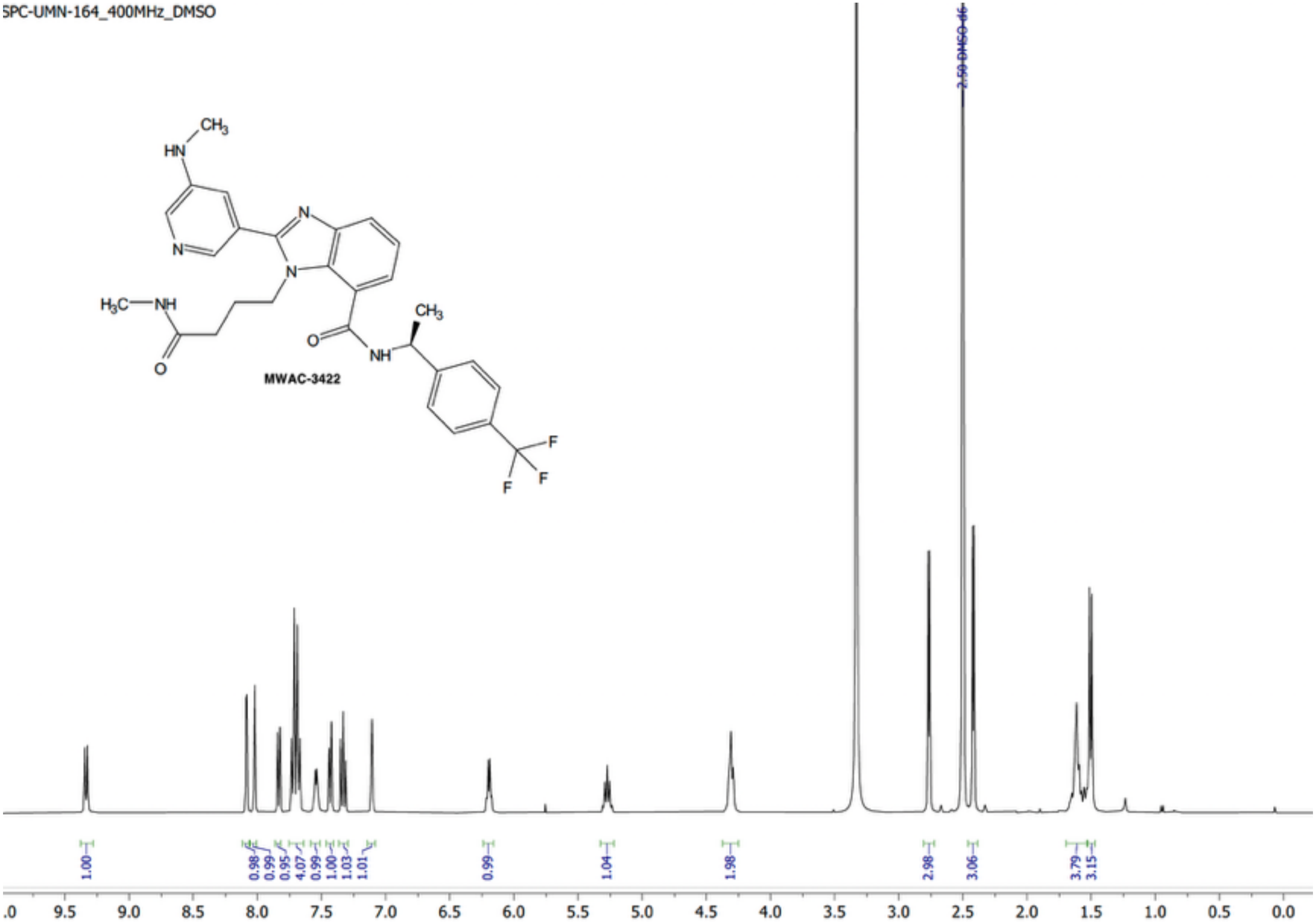

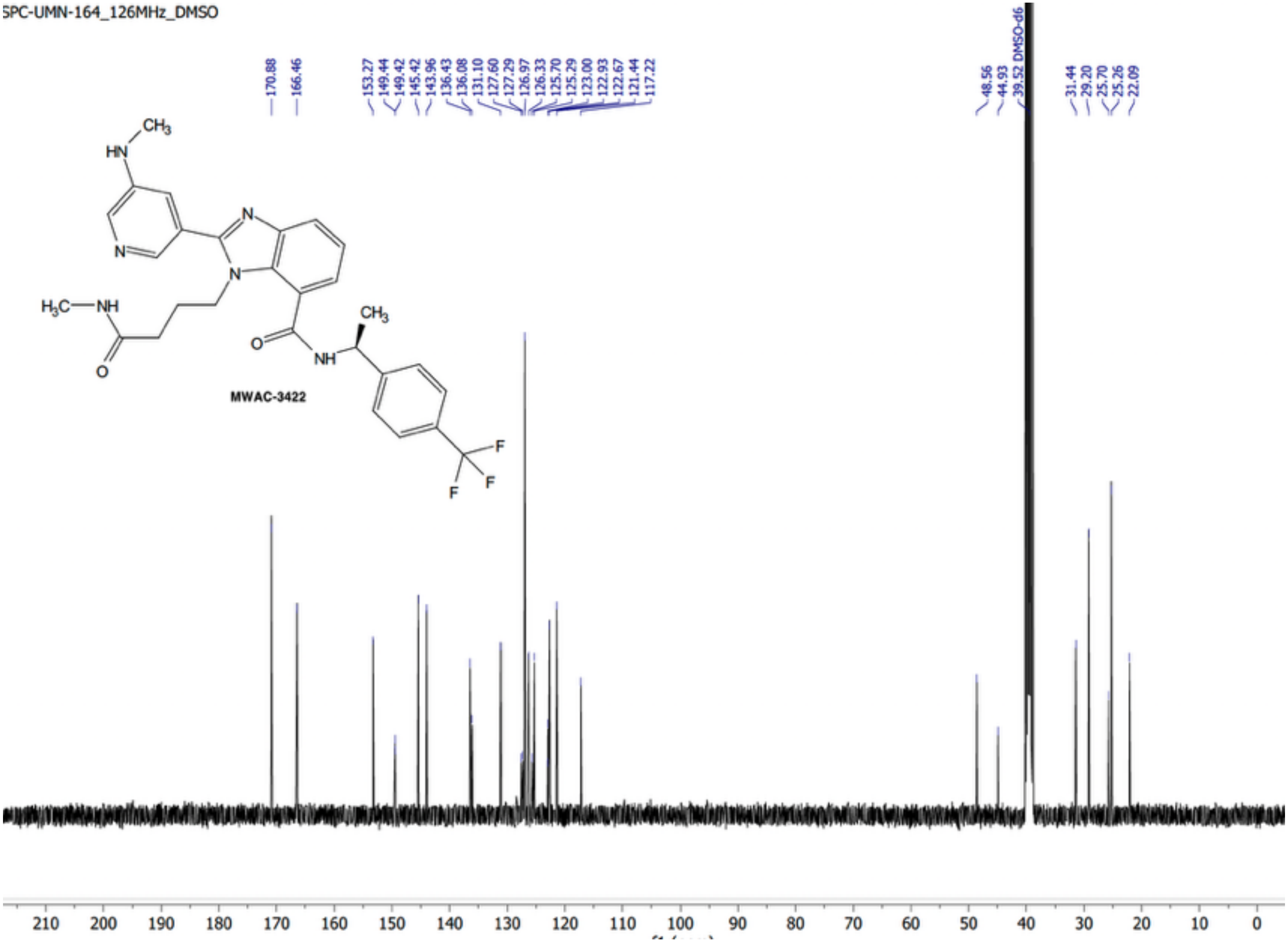

SPC-UMN-164_126MHz_DMSO
170.88
166.46
153.27
149.44
149.42
145.42
143.96
136.43
136.08
131.10
127.60
127.29
126.97
126.33
125.70
125.29
123.00
122.93
122.67
121.44
117.22
48.56
44.93
39.52 DMSO-d6
31.44
29.20
25.70
25.26
22.09
$CH_3$
HN
N
N
N
$H_3C$
NH
O
O
NH
$CH_3$
F
F
F
MWAC-3422
210 200 190 180 170 160 150 140 130 120 110 100 90 80 70 60 50 40 30 20 10 0

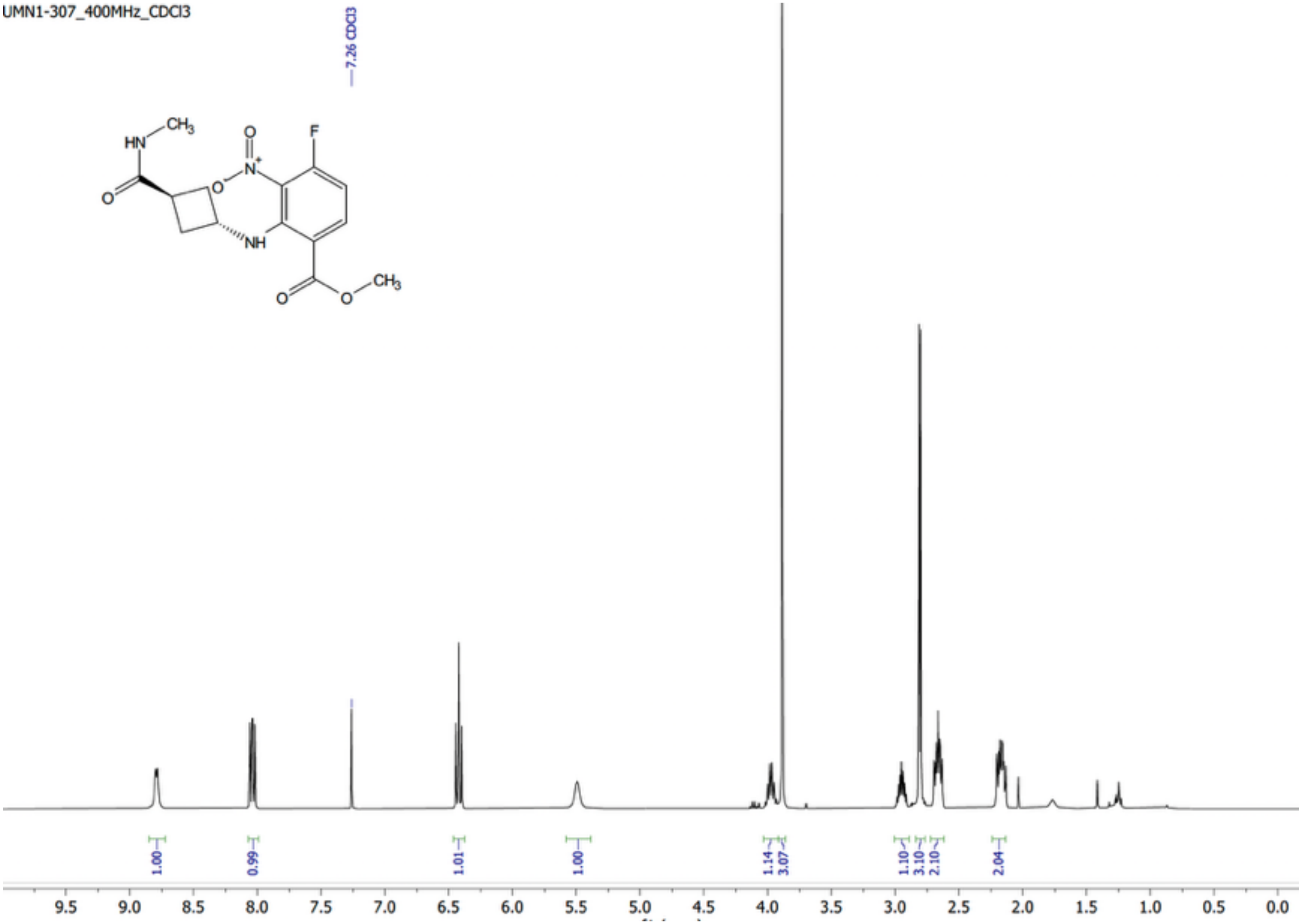

UMN1-307_400MHz_CDCl3
7.26 CDCl3
HN
$CH_3$
O
O
$N^+$
$O^-$
F
NH
O
O
$CH_3$
1.00
0.99
1.01
1.00
1.14
3.07
1.10
3.10
2.10
2.04
9.5 9.0 8.5 8.0 7.5 7.0 6.5 6.0 5.5 5.0 4.5 4.0 3.5 3.0 2.5 2.0 1.5 1.0 0.5 0.0

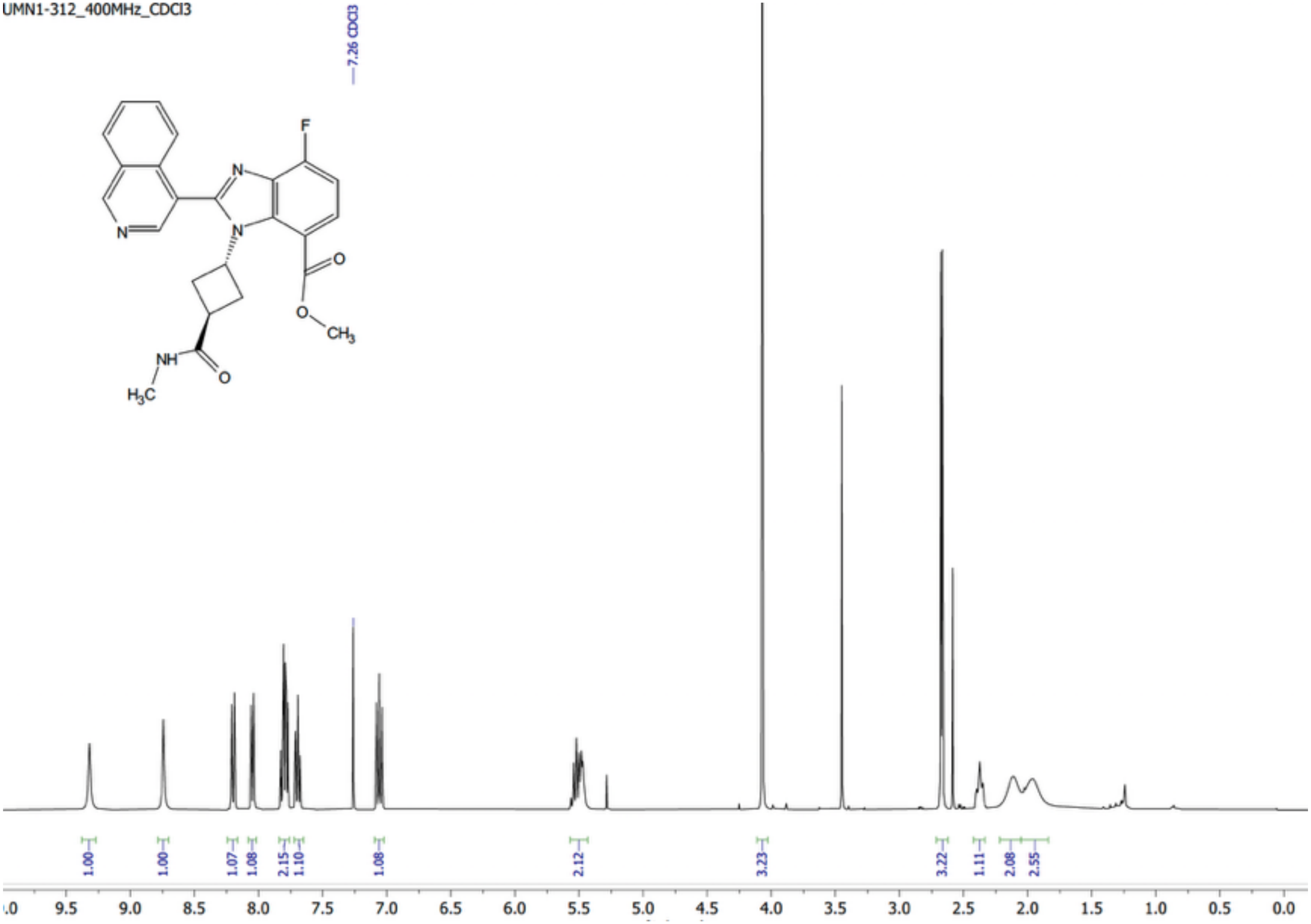

UMN1-312_400MHz_CDCl3
7.26 CDCl3
F
N
N
N
O
O
$CH_3$
NH
O
$H_3C$
1.00
1.00
1.07
1.08
2.15
1.10
1.08
2.12
3.23
3.22
1.11
2.08
2.55
9.5
9.0
8.5
8.0
7.5
7.0
6.5
6.0
5.5
5.0
4.5
4.0
3.5
3.0
2.5
2.0
1.5
1.0
0.5
0.0

JMN1-314_400MHz_MeOD

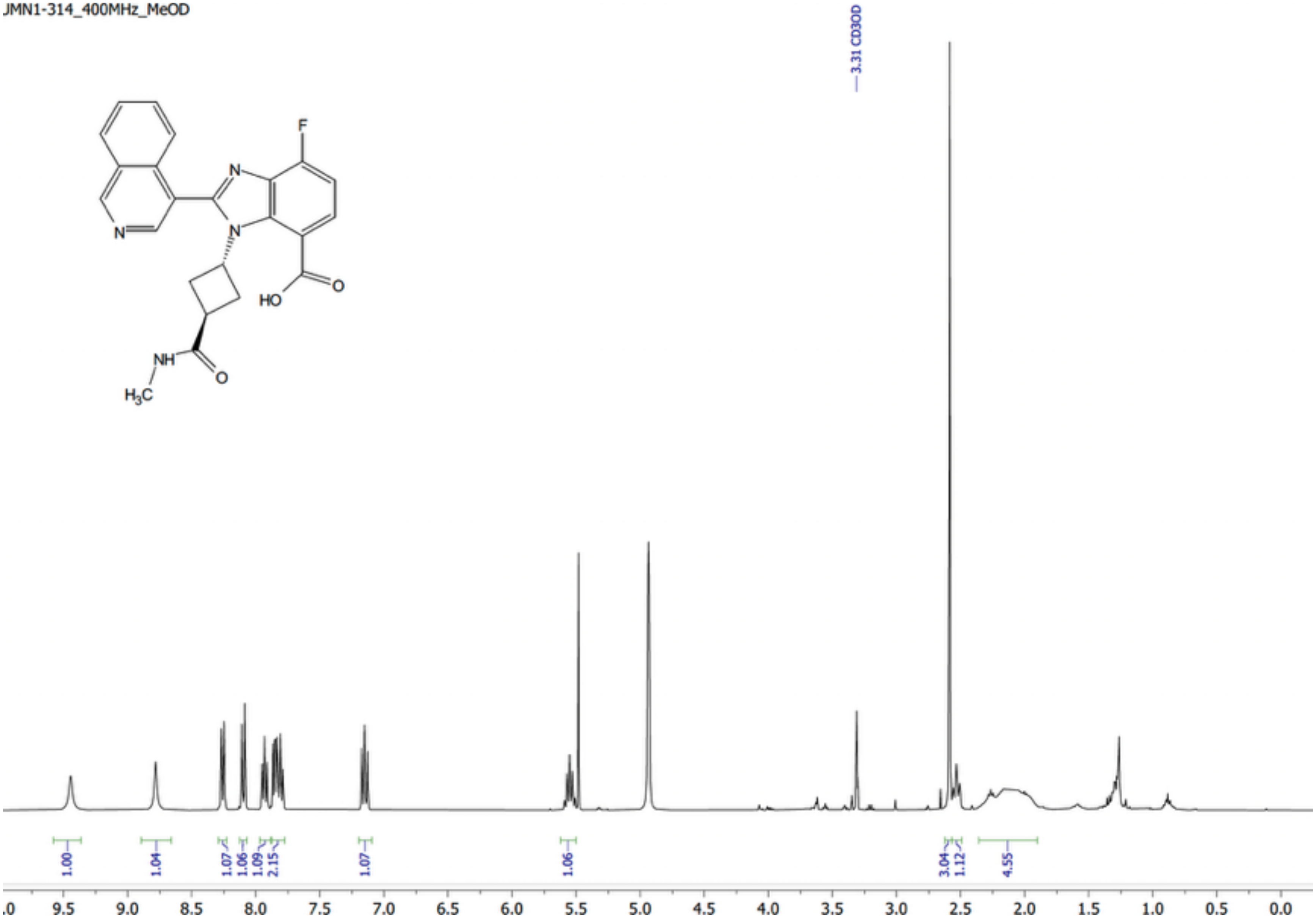

SPC-UMN-135_400MHz_DMSO

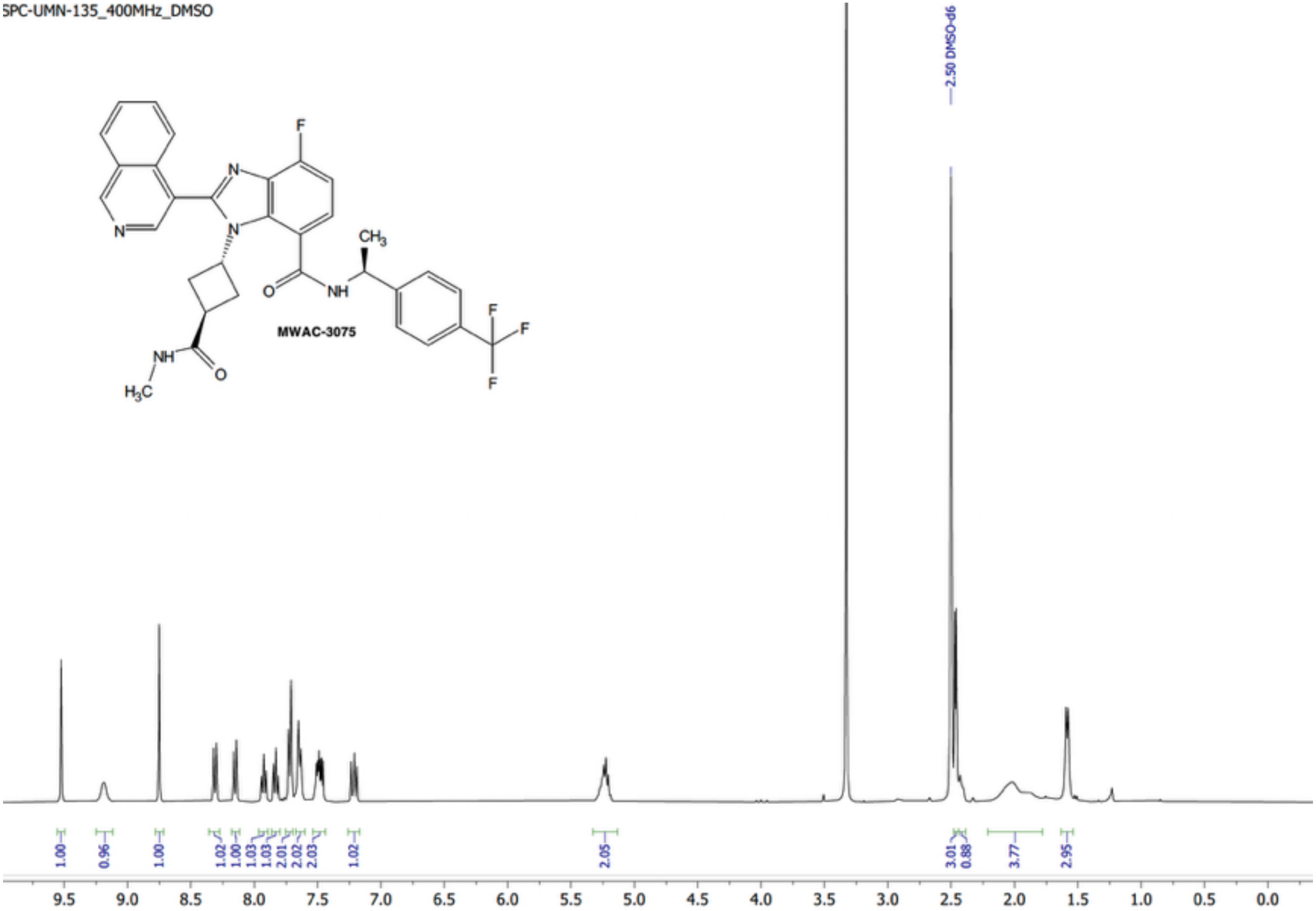

SPC-UMN-135_126MHz_DMSO

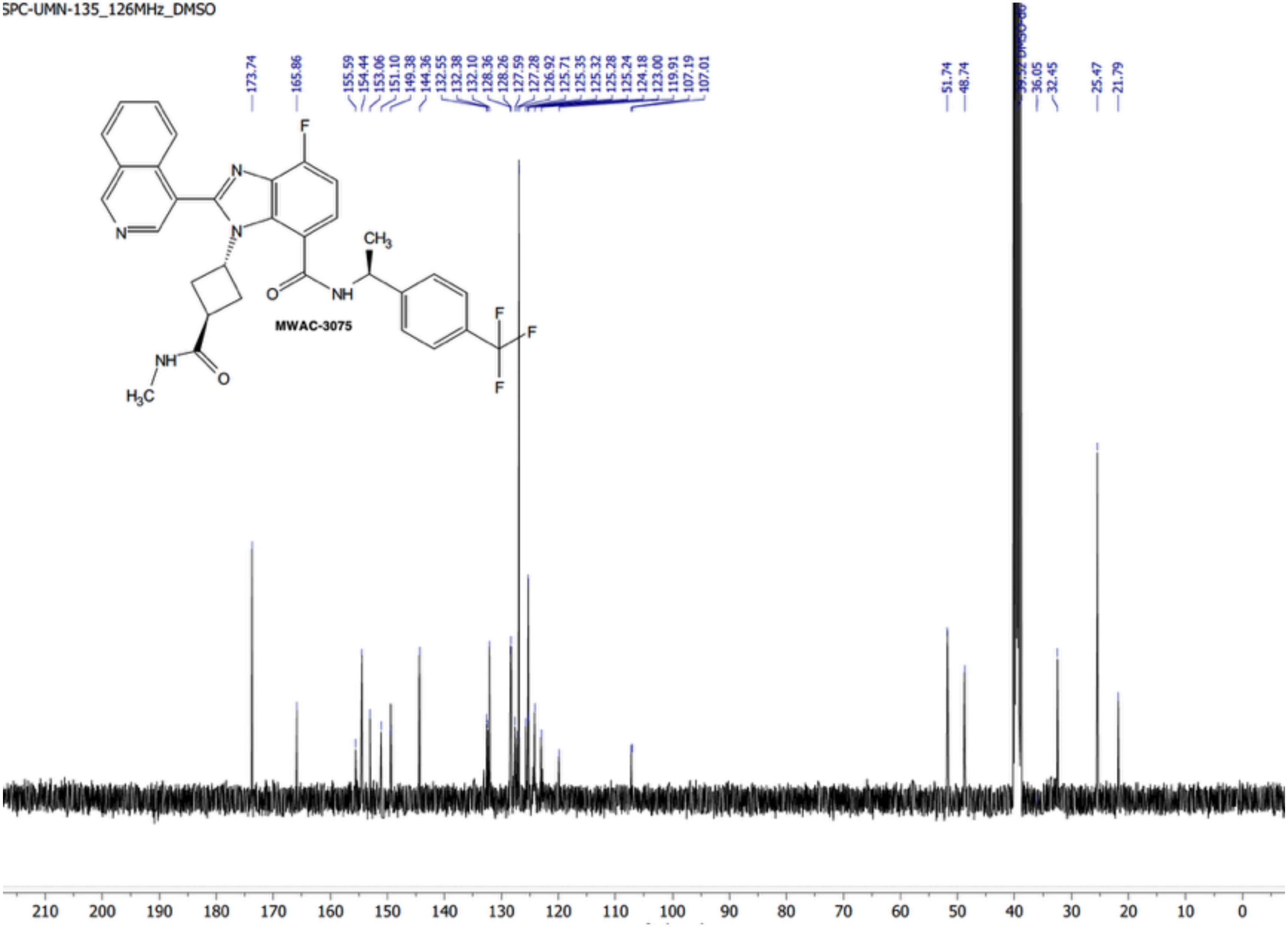

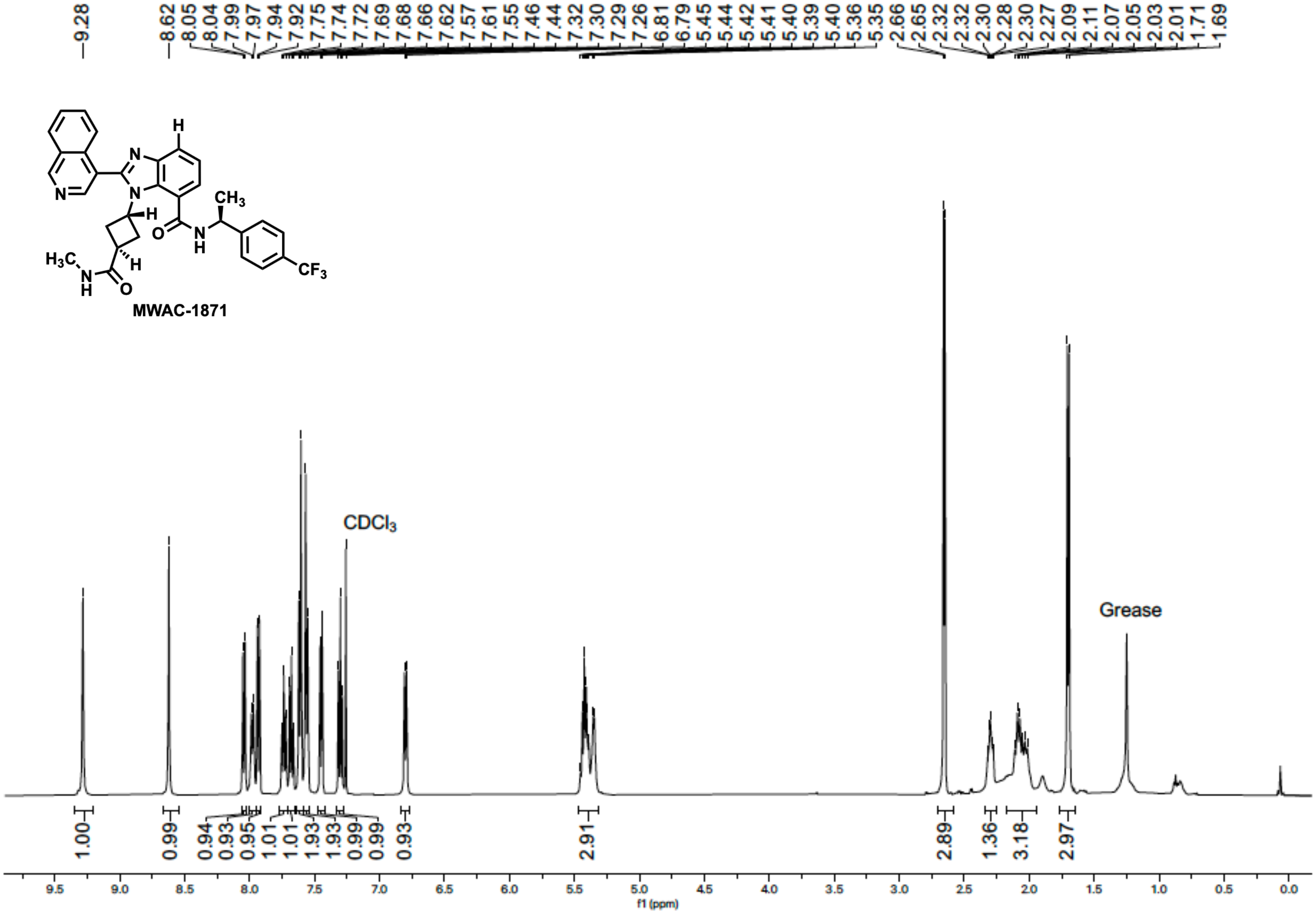

9.28 8.62 8.05 8.04 7.99 7.97 7.94 7.92 7.75 7.74 7.72 7.69 7.68 7.66 7.62 7.57 7.61 7.55 7.46 7.44 7.32 7.30 7.29 7.26 6.81 6.79 5.45 5.44 5.42 5.41 5.40 5.39 5.40 5.36 5.35 2.66 2.65 2.32 2.32 2.30 2.28 2.30 2.27 2.09 2.11 2.07 2.05 2.03 2.01 1.71 1.69
H
N
N
N
$CH_3$
H
O
N
H
H
$H_3C$
N
H
O
$CF_3$
MWAC-1871
$CDCl_3$
Grease
1.00 0.99 0.94 0.93 0.95 1.01 1.01 1.93 1.93 0.99 0.99 0.93 2.91 2.89 1.36 3.18 2.97
9.5 9.0 8.5 8.0 7.5 7.0 6.5 6.0 5.5 5.0 4.5 4.0 3.5 3.0 2.5 2.0 1.5 1.0 0.5 0.0
f1 (ppm)

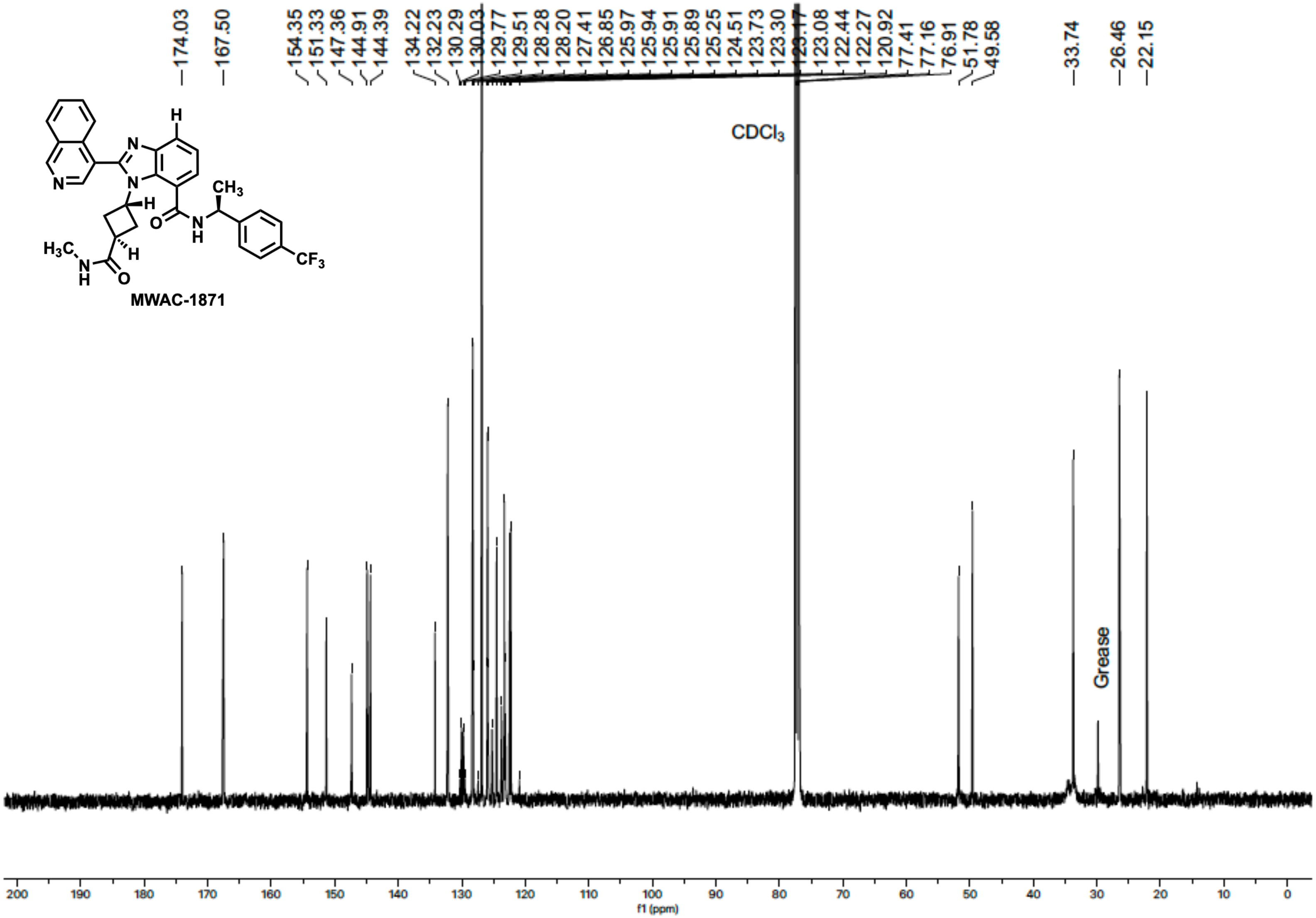

174.03
167.50
154.35
151.33
147.36
144.91
144.39
134.22
132.23
130.29
130.03
129.77
129.51
128.28
128.20
127.41
126.85
125.97
125.94
125.91
125.89
125.25
124.51
123.73
123.30
123.17
123.08
122.44
122.27
120.92
77.41
77.16
76.91
51.78
49.58
33.74
26.46
22.15
$CDCl_3$
Grease
H
N
N
N
H
$CH_3$
O
N
H
$CF_3$
H
$H_3C$
N
H
O
MWAC-1871
200 190 180 170 160 150 140 130 120 110 100 90 80 70 60 50 40 30 20 10 0
f1 (ppm)

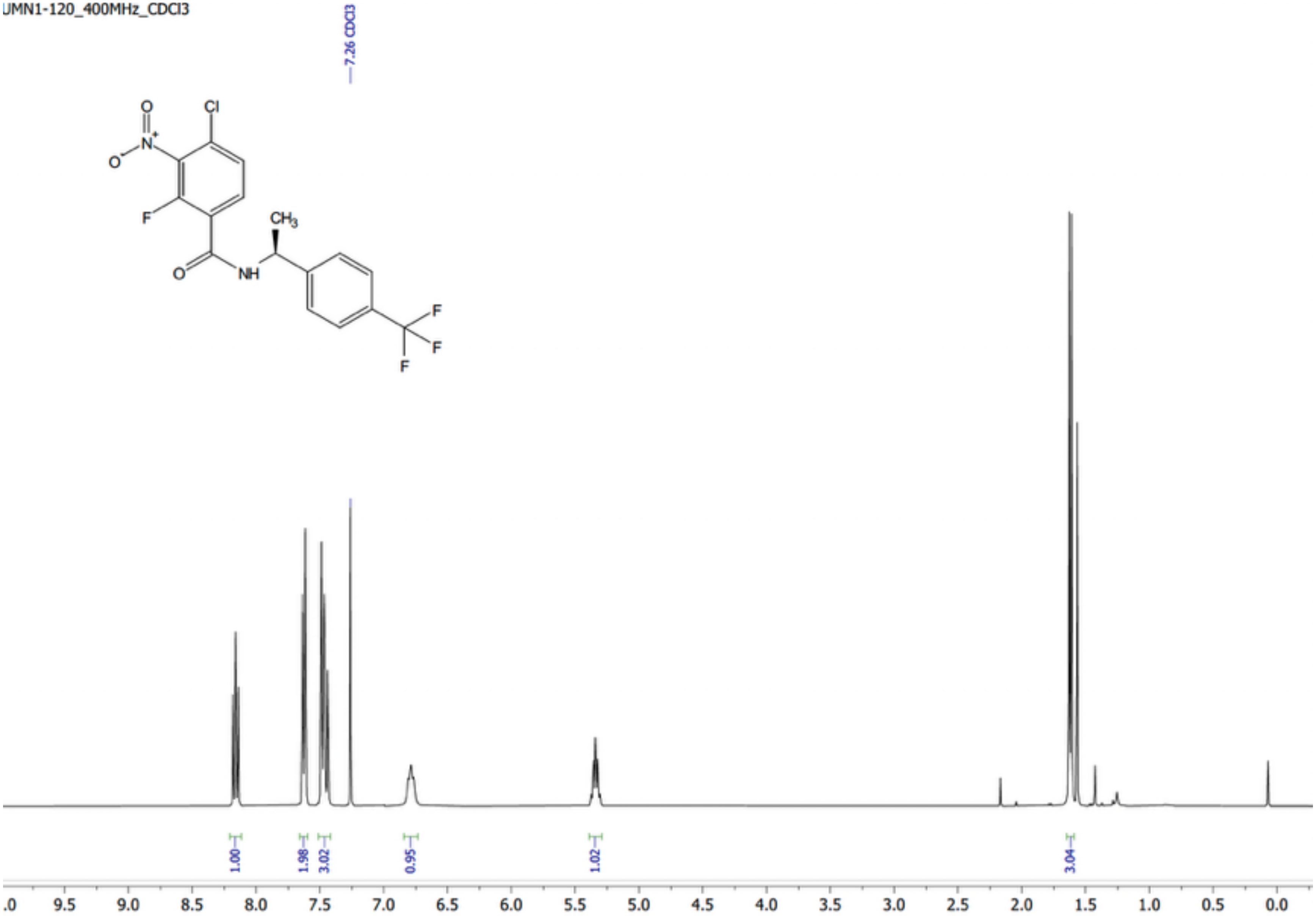

UMN1-120_400MHz_CDCl3
7.26 CDCl3
O
Cl
N+
O-
F
CH3
O
NH
F
F
F
1.00
1.98
3.02
0.95
1.02
3.04
.0 9.5 9.0 8.5 8.0 7.5 7.0 6.5 6.0 5.5 5.0 4.5 4.0 3.5 3.0 2.5 2.0 1.5 1.0 0.5 0.0

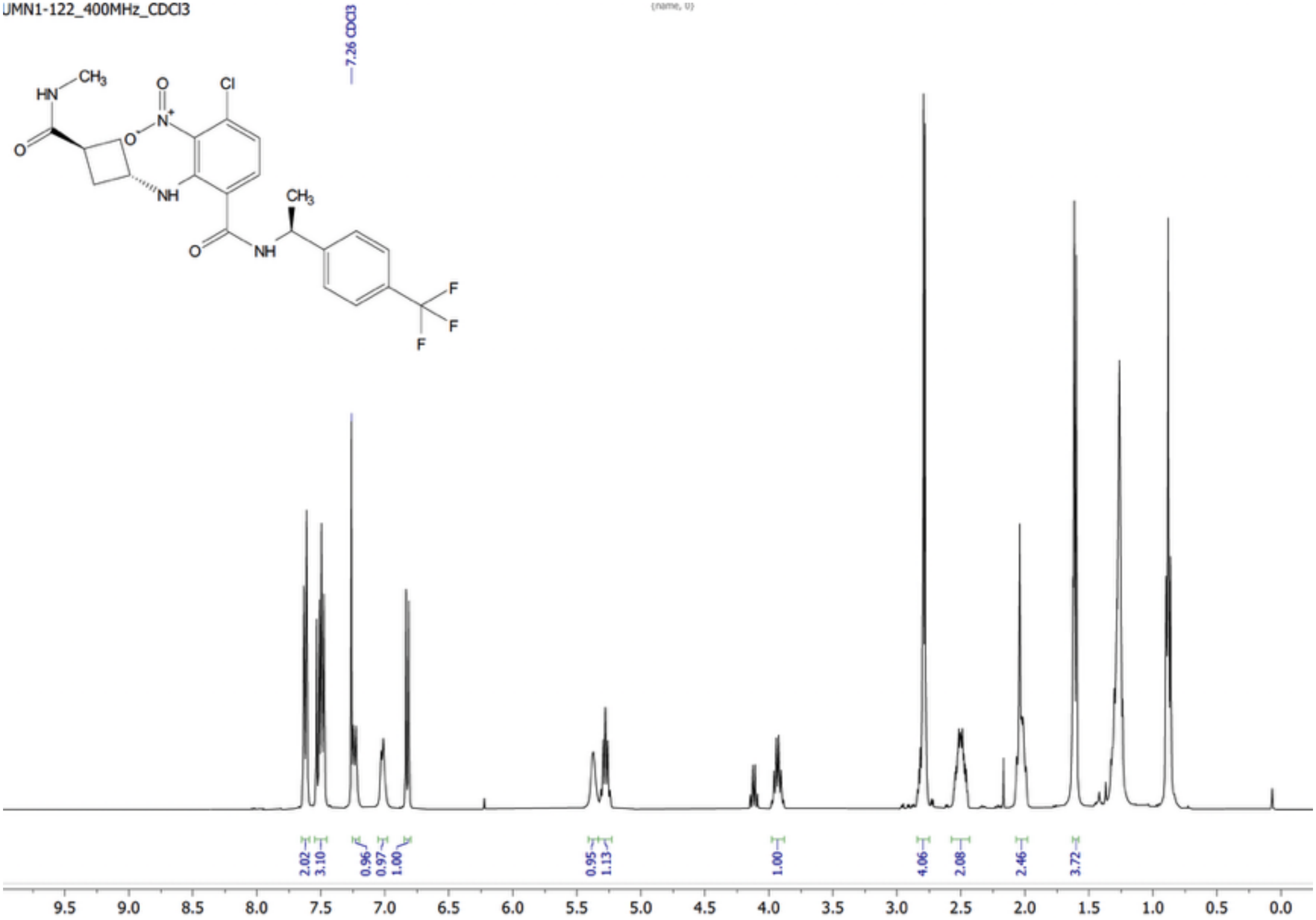

UMN1-122_400MHz_CDCl3
{name, 0}
7.26 CDCl3
$CH_3$
HN
O
O
$N^+$
$O^-$
Cl
NH
$CH_3$
O
NH
F
F
F
2.02
3.10
0.96
0.97
1.00
0.95
1.13
1.00
4.06
2.08
2.46
3.72
9.5 9.0 8.5 8.0 7.5 7.0 6.5 6.0 5.5 5.0 4.5 4.0 3.5 3.0 2.5 2.0 1.5 1.0 0.5 0.0

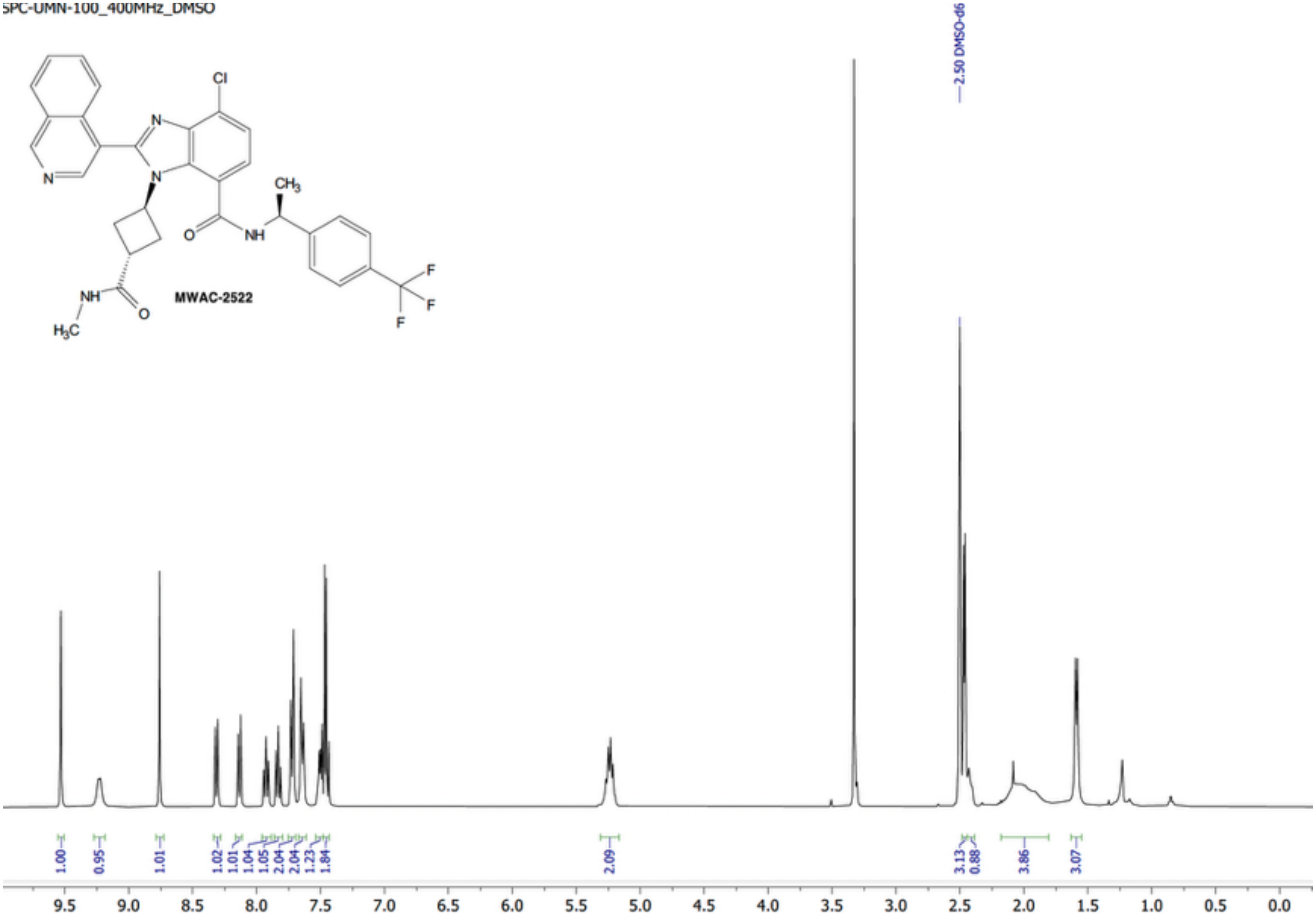

SPC-UMN-100_400MHz_DMSO
Cl
N
N
N
CH3
O
NH
F
F
F
NH
O
H3C
MWAC-2522
2.50 DMSO-d6
1.00
0.95
1.01
1.02
1.01
1.04
1.05
2.04
2.04
1.23
1.84
2.09
3.13
0.88
3.86
3.07
9.5 9.0 8.5 8.0 7.5 7.0 6.5 6.0 5.5 5.0 4.5 4.0 3.5 3.0 2.5 2.0 1.5 1.0 0.5 0.0

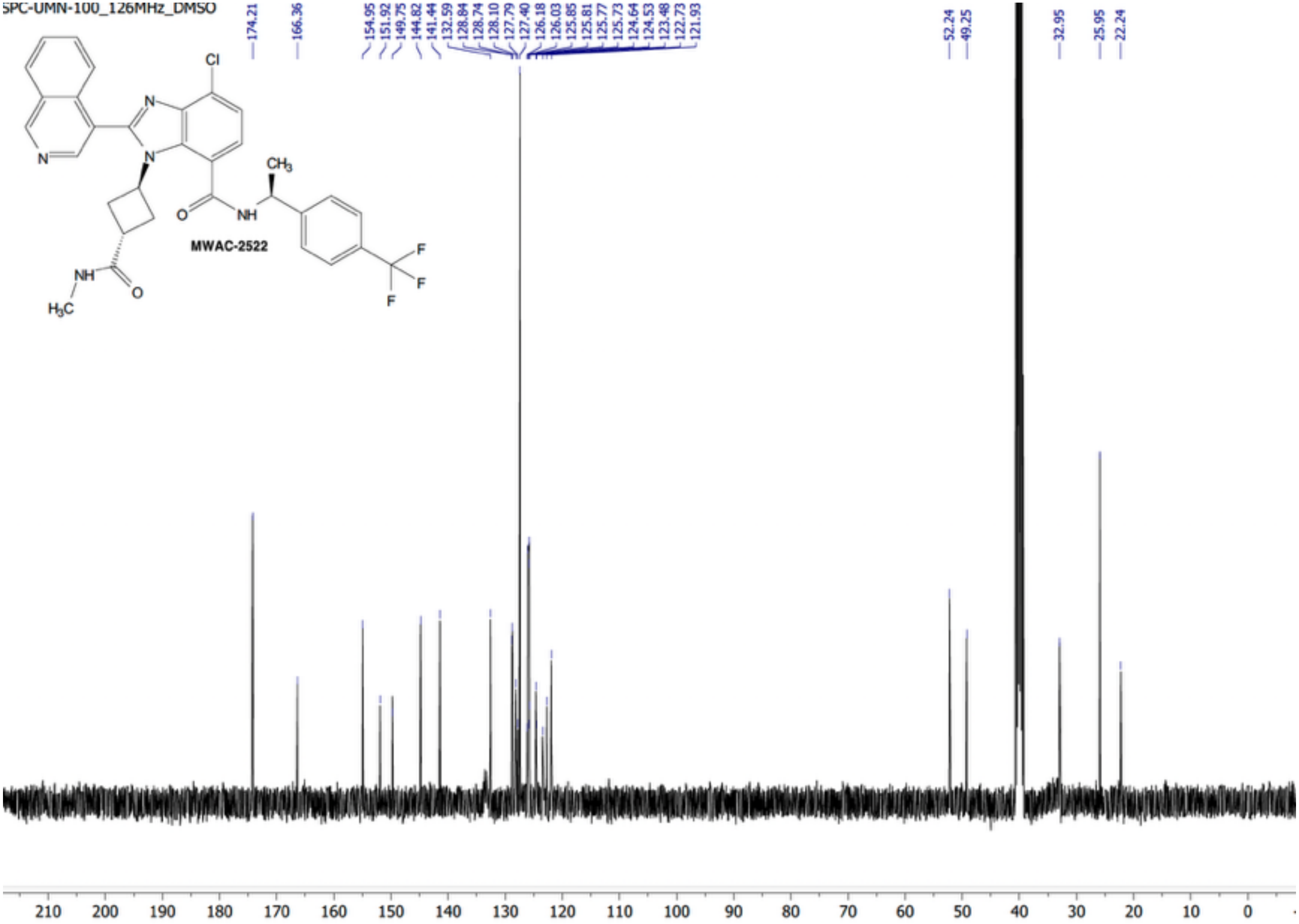

SPC-UMN-100_126MHz_DMSO
174.21
166.36
154.95
151.92
149.75
144.82
141.44
132.59
128.84
128.74
128.10
127.79
127.40
126.18
126.03
125.85
125.81
125.77
125.73
124.64
124.53
123.48
122.73
121.93
52.24
49.25
32.95
25.95
22.24
Cl
N
N
N
$CH_3$
O
NH
MWAC-2522
F
F
F
NH
O
$H_3C$
210 200 190 180 170 160 150 140 130 120 110 100 90 80 70 60 50 40 30 20 10 0

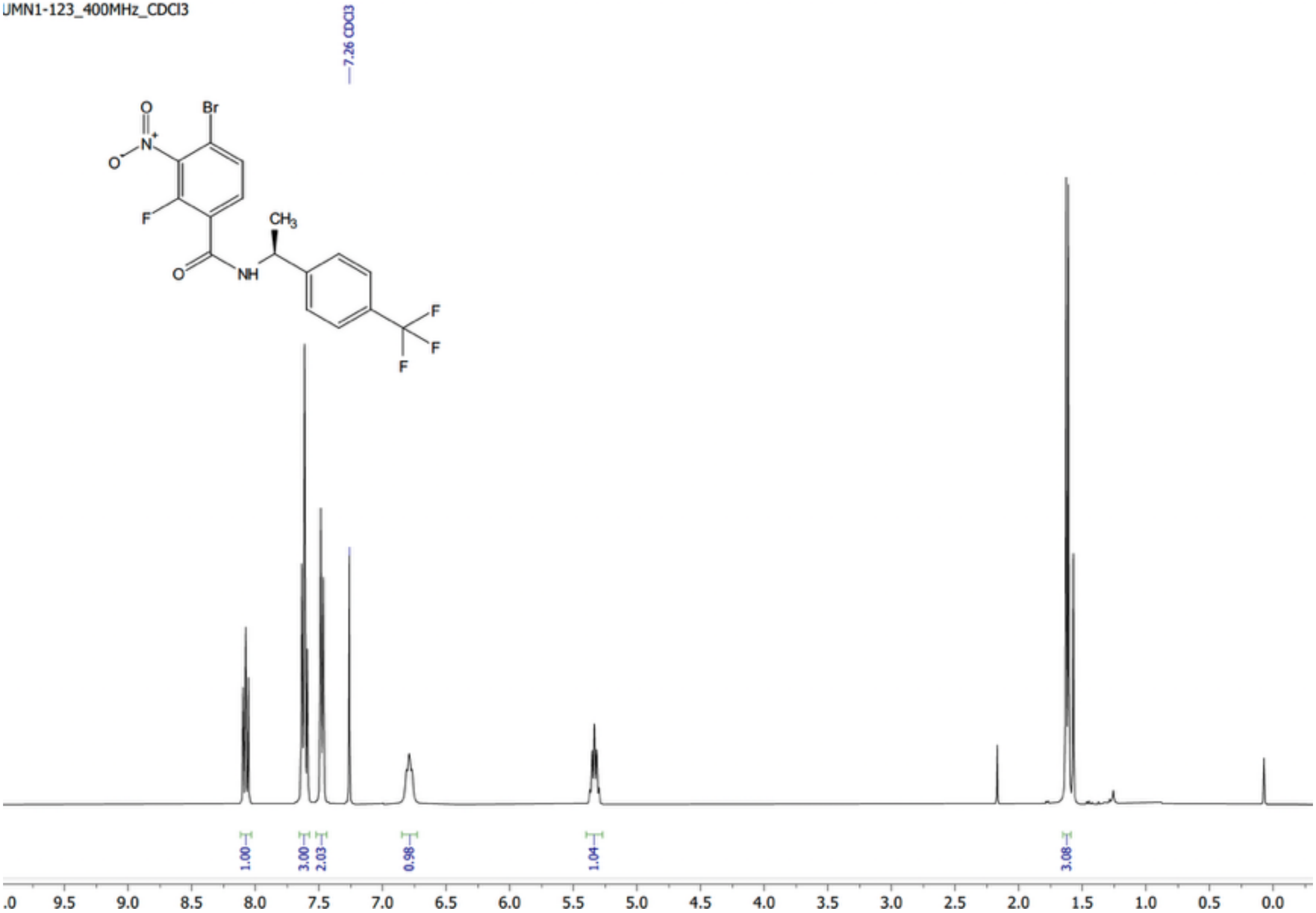

UMN1-123_400MHz_CDCl3
7.26 CDCl3
O
Br
N+
O-
F
CH3
O
NH
F
F
F
1.00
3.00
2.03
0.98
1.04
3.08
.0
9.5
9.0
8.5
8.0
7.5
7.0
6.5
6.0
5.5
5.0
4.5
4.0
3.5
3.0
2.5
2.0
1.5
1.0
0.5
0.0

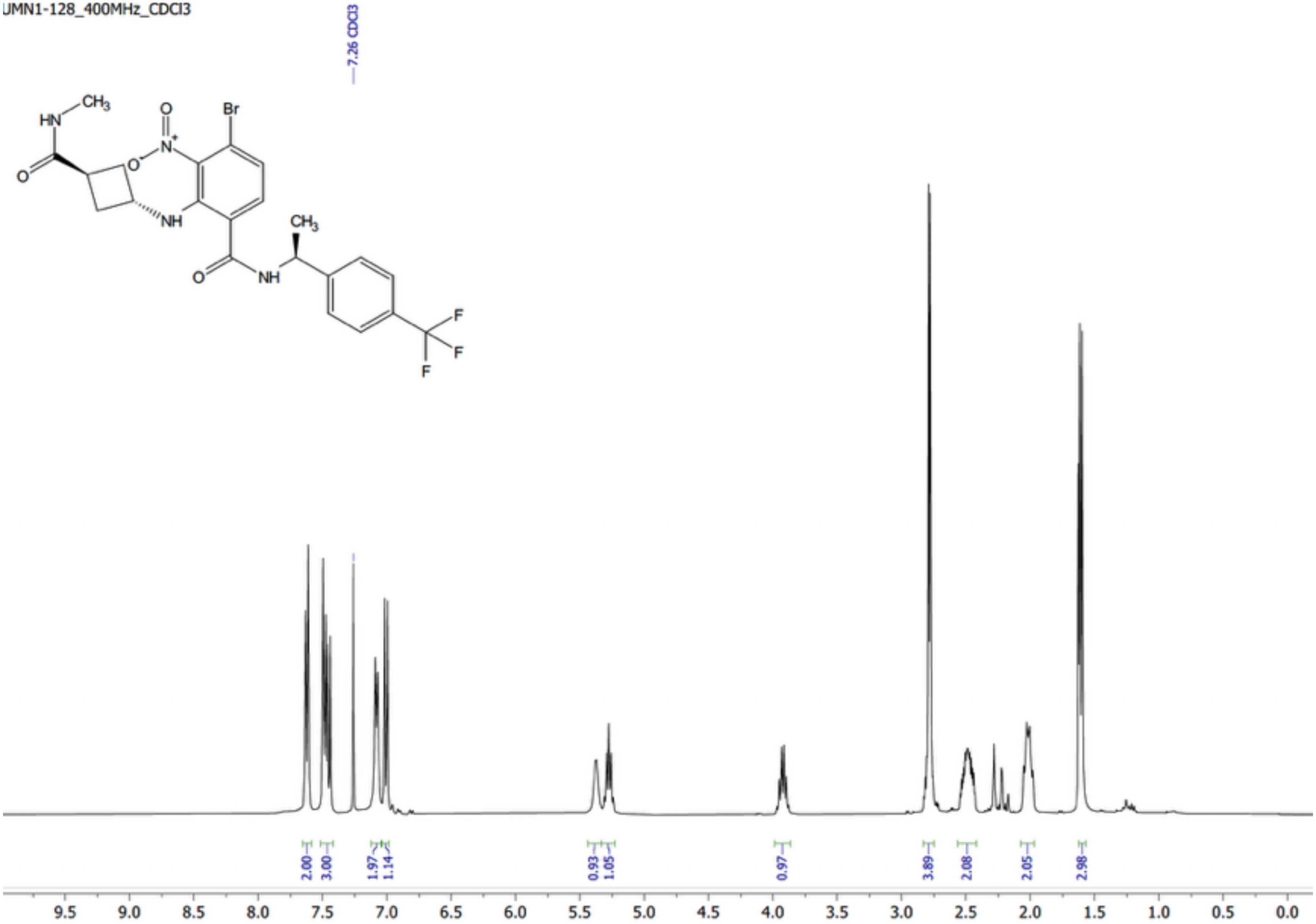

UMN1-128_400MHz_CDCl3
7.26 CDCl3
$CH_3$
HN
O
O
$N^+$
$O^-$
Br
NH
$CH_3$
O
NH
F
F
F
2.00
3.00
1.97
1.14
0.93
1.05
0.97
3.89
2.08
2.05
2.98
9.5 9.0 8.5 8.0 7.5 7.0 6.5 6.0 5.5 5.0 4.5 4.0 3.5 3.0 2.5 2.0 1.5 1.0 0.5 0.0

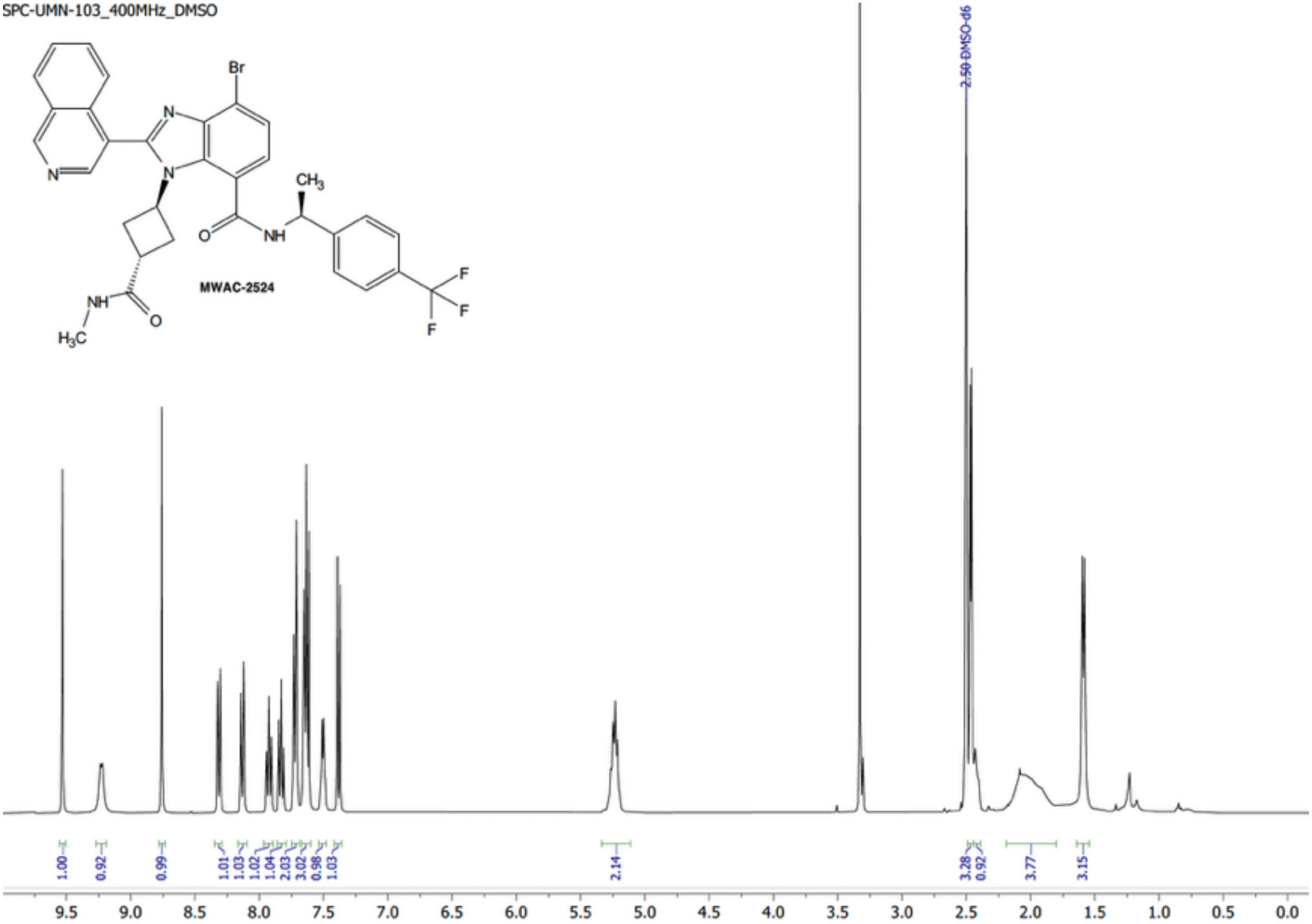

SPC-UMN-103_400MHz_DMSO
Br
N
N
N
$CH_3$
O
NH
F
F
F
NH
O
$H_3C$
MWAC-2524
2.50 DMSO-d6
1.00
0.92
0.99
1.01
1.03
1.02
1.04
2.03
3.02
0.98
1.03
2.14
3.28
0.92
3.77
3.15
9.5
9.0
8.5
8.0
7.5
7.0
6.5
6.0
5.5
5.0
4.5
4.0
3.5
3.0
2.5
2.0
1.5
1.0
0.5
0.0

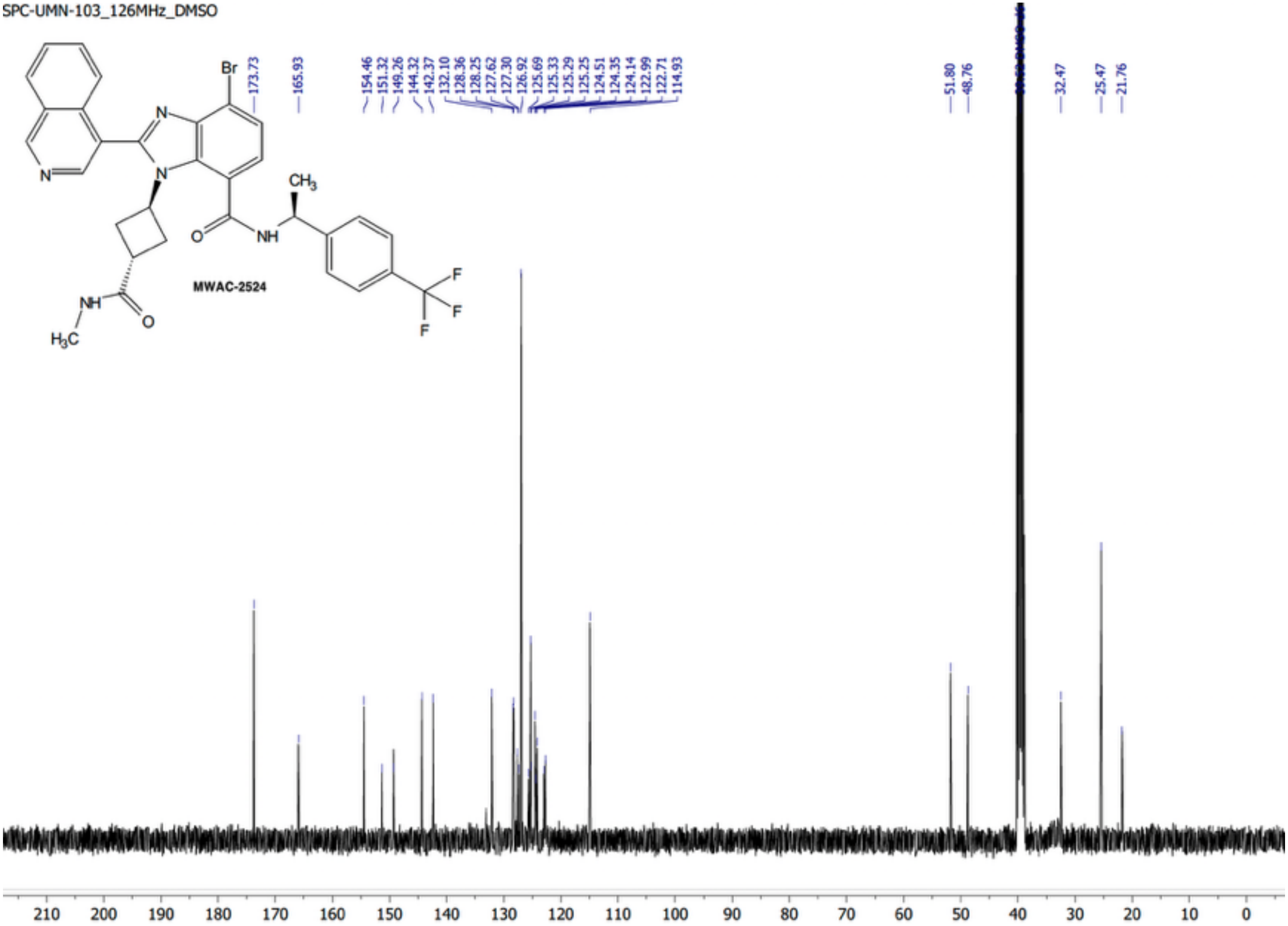

SPC-UMN-103_126MHz_DMSO
Br
N
N
N
$CH_3$
O
NH
F
F
F
NH
O
$H_3C$
MWAC-2524
173.73
165.93
154.46
151.32
149.26
144.32
142.37
132.10
128.36
128.25
127.62
127.30
126.92
125.69
125.33
125.29
125.25
124.51
124.35
124.14
122.99
122.71
114.93
51.80
48.76
32.47
25.47
21.76
210 200 190 180 170 160 150 140 130 120 110 100 90 80 70 60 50 40 30 20 10 0

SPC-UMN-136_400MHz_DMSO

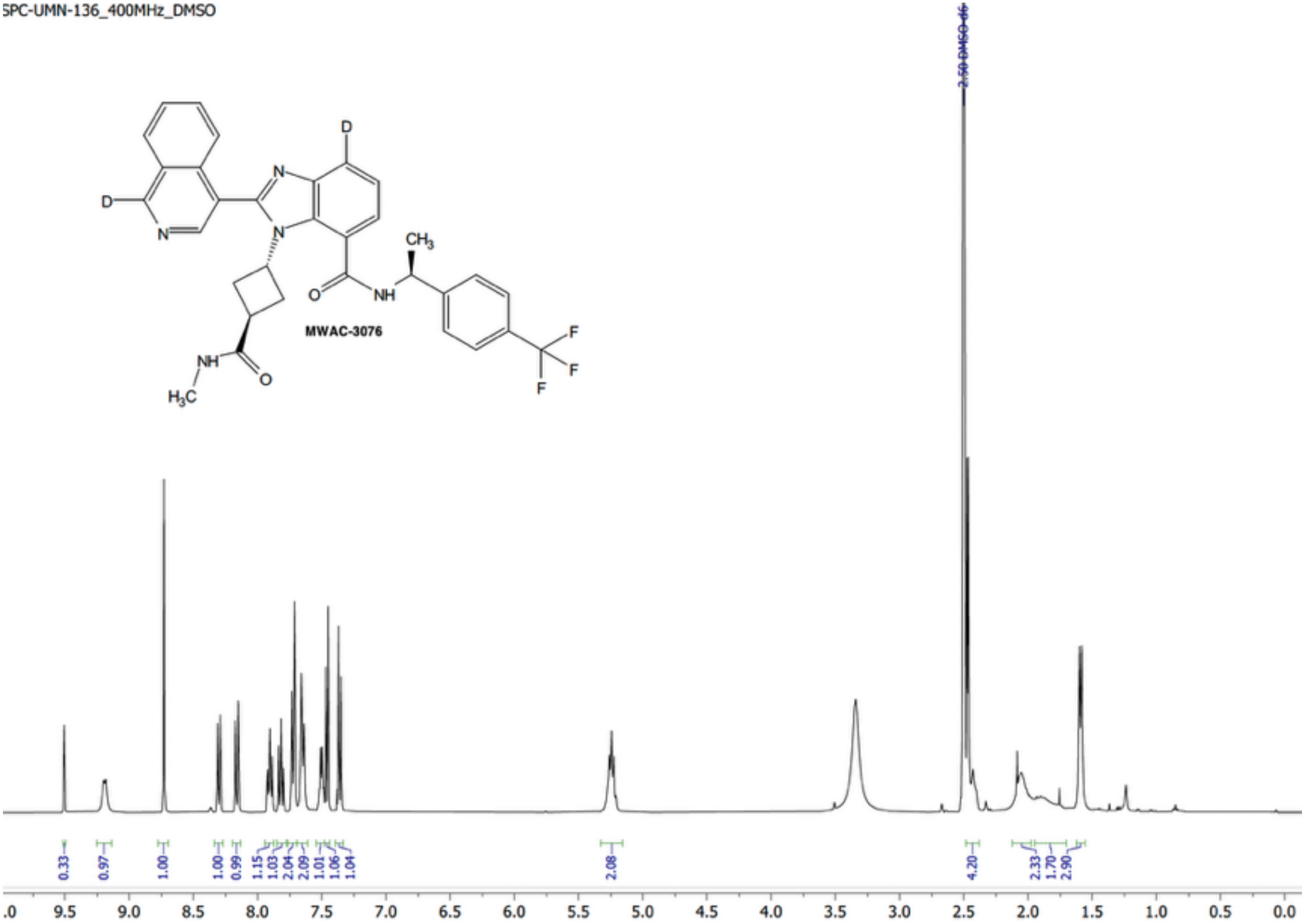

SPC-UMN-136_126MHz_DMSO

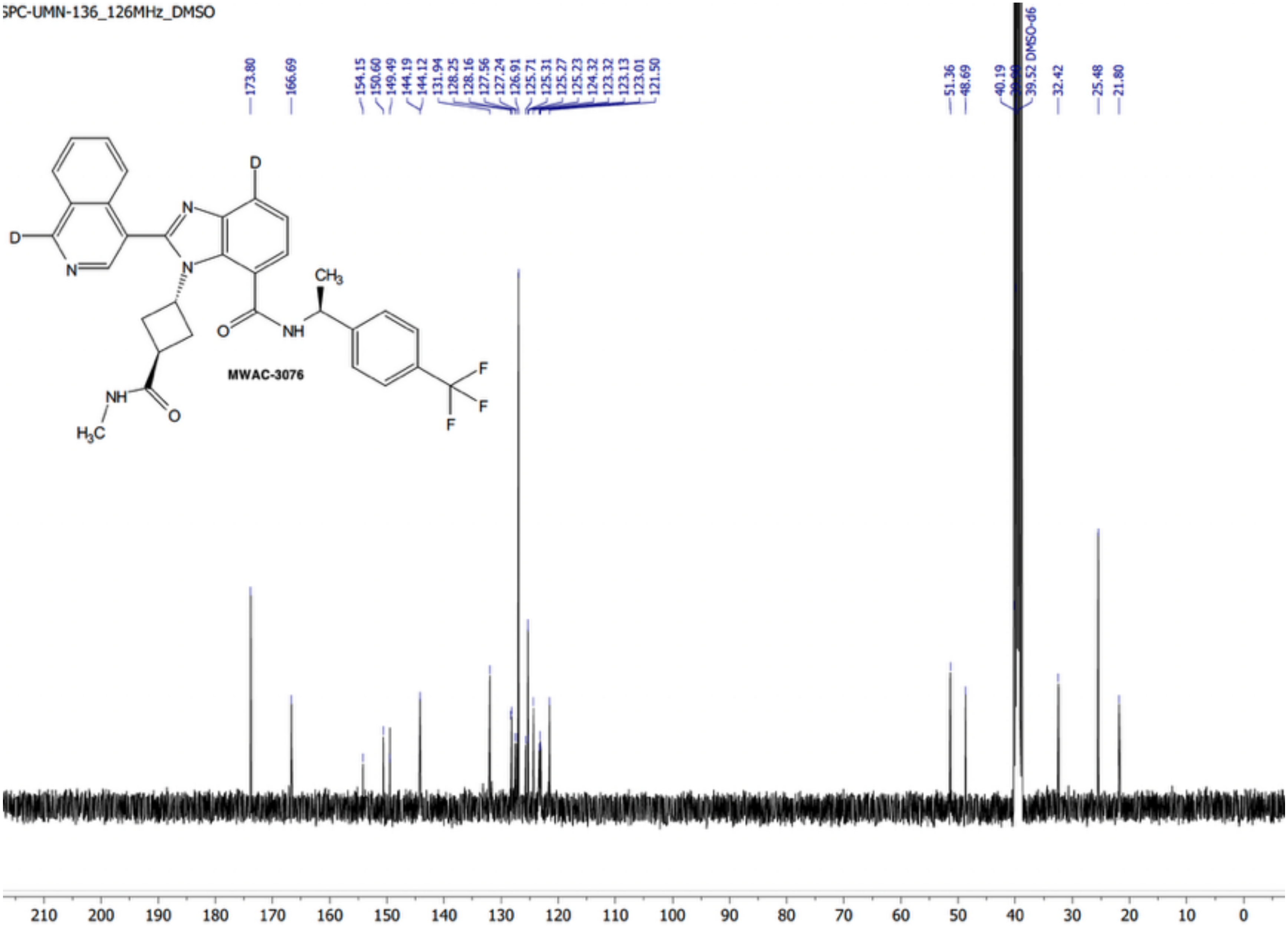

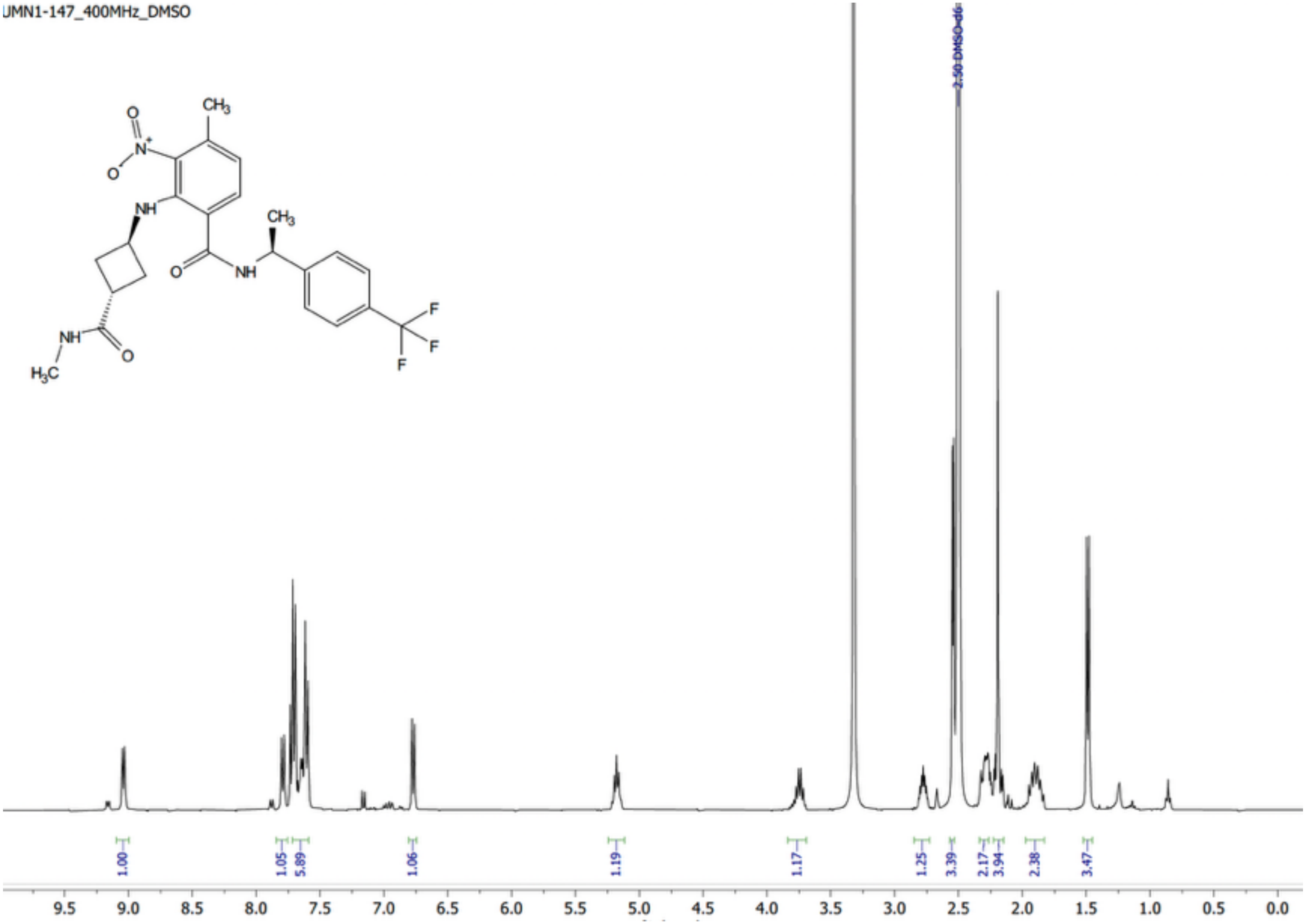

UMN1-147_400MHz_DMSO
2.50 DMSO-d6
$CH_3$
O
$N^+$
$O^-$
NH
$CH_3$
O
NH
F
F
F
NH
O
$H_3C$
1.00
1.05
5.89
1.06
1.19
1.17
1.25
3.39
2.17
3.94
2.38
3.47
9.5 9.0 8.5 8.0 7.5 7.0 6.5 6.0 5.5 5.0 4.5 4.0 3.5 3.0 2.5 2.0 1.5 1.0 0.5 0.0

SPC-UMN-102_400MHz_DMSO

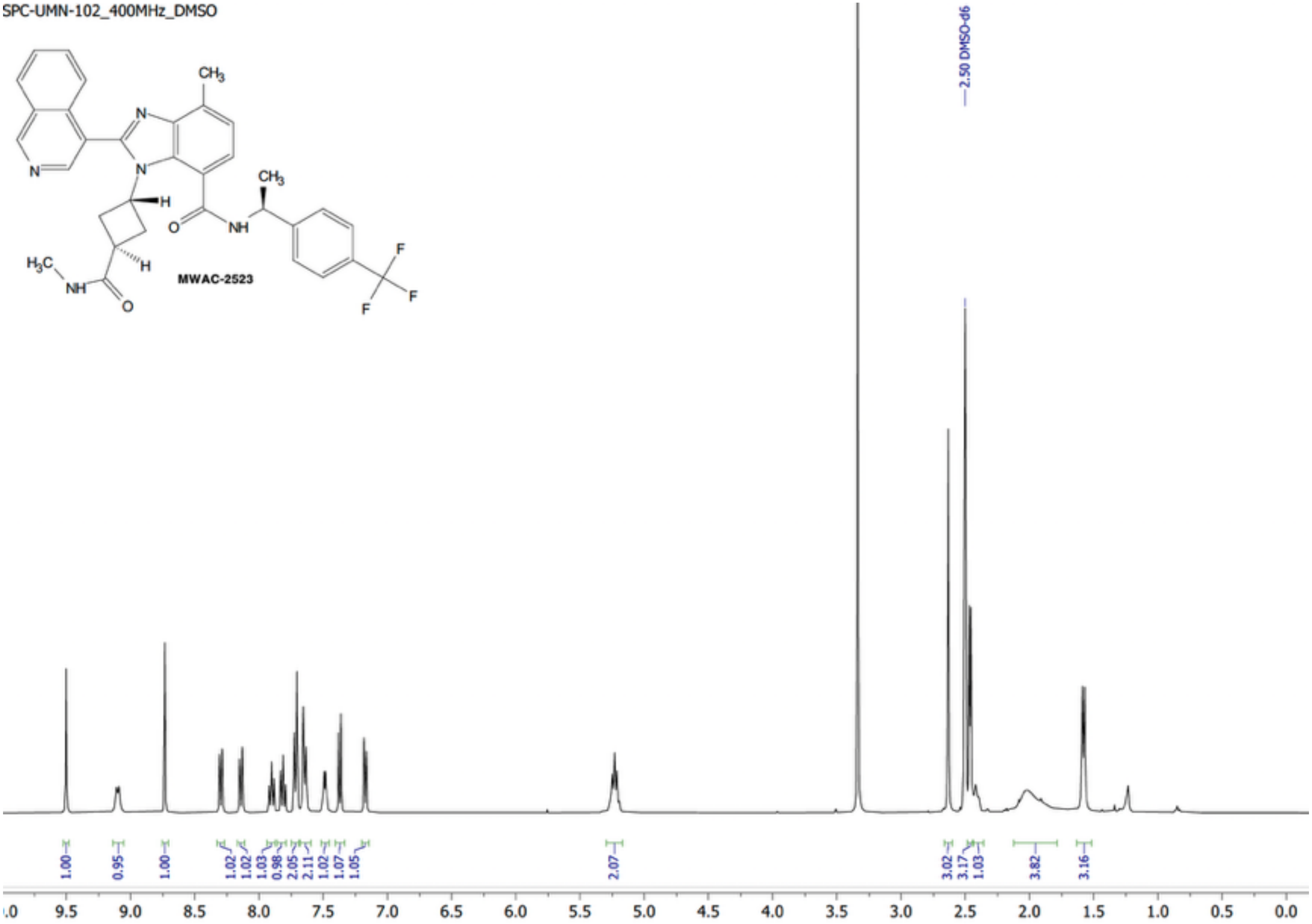

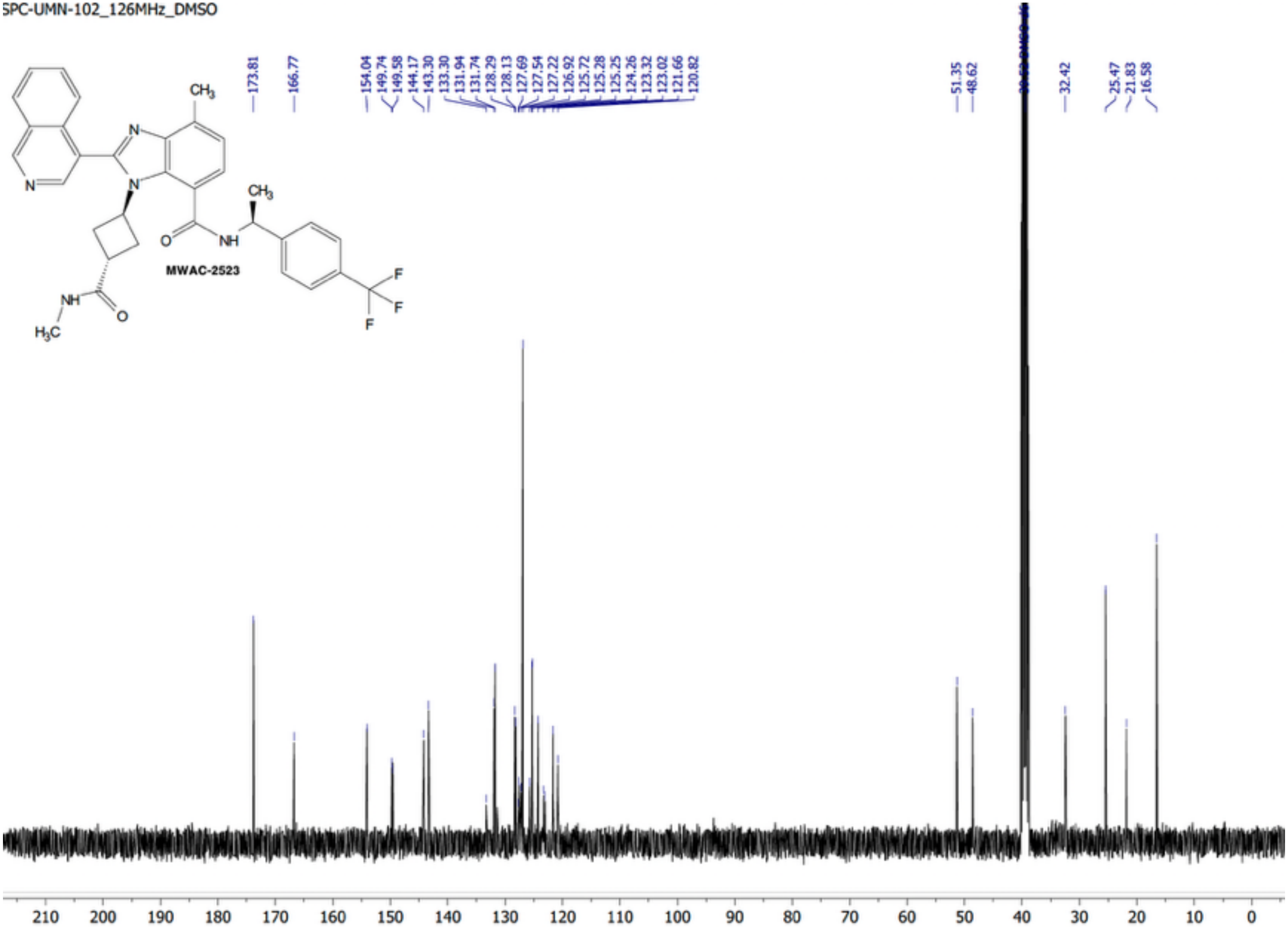

SPC-UMN-102_126MHz_DMSO
173.81
166.77
154.04
149.74
149.58
144.17
143.30
133.30
131.94
131.74
128.29
128.13
127.69
127.54
127.22
126.92
125.72
125.28
125.25
124.26
123.32
123.02
121.66
120.82
51.35
48.62
39.52 DMSO-d6
32.42
25.47
21.83
16.58
$CH_3$
N
N
N
$CH_3$
O
NH
MWAC-2523
F
F
F
NH
O
$H_3C$
210 200 190 180 170 160 150 140 130 120 110 100 90 80 70 60 50 40 30 20 10 0

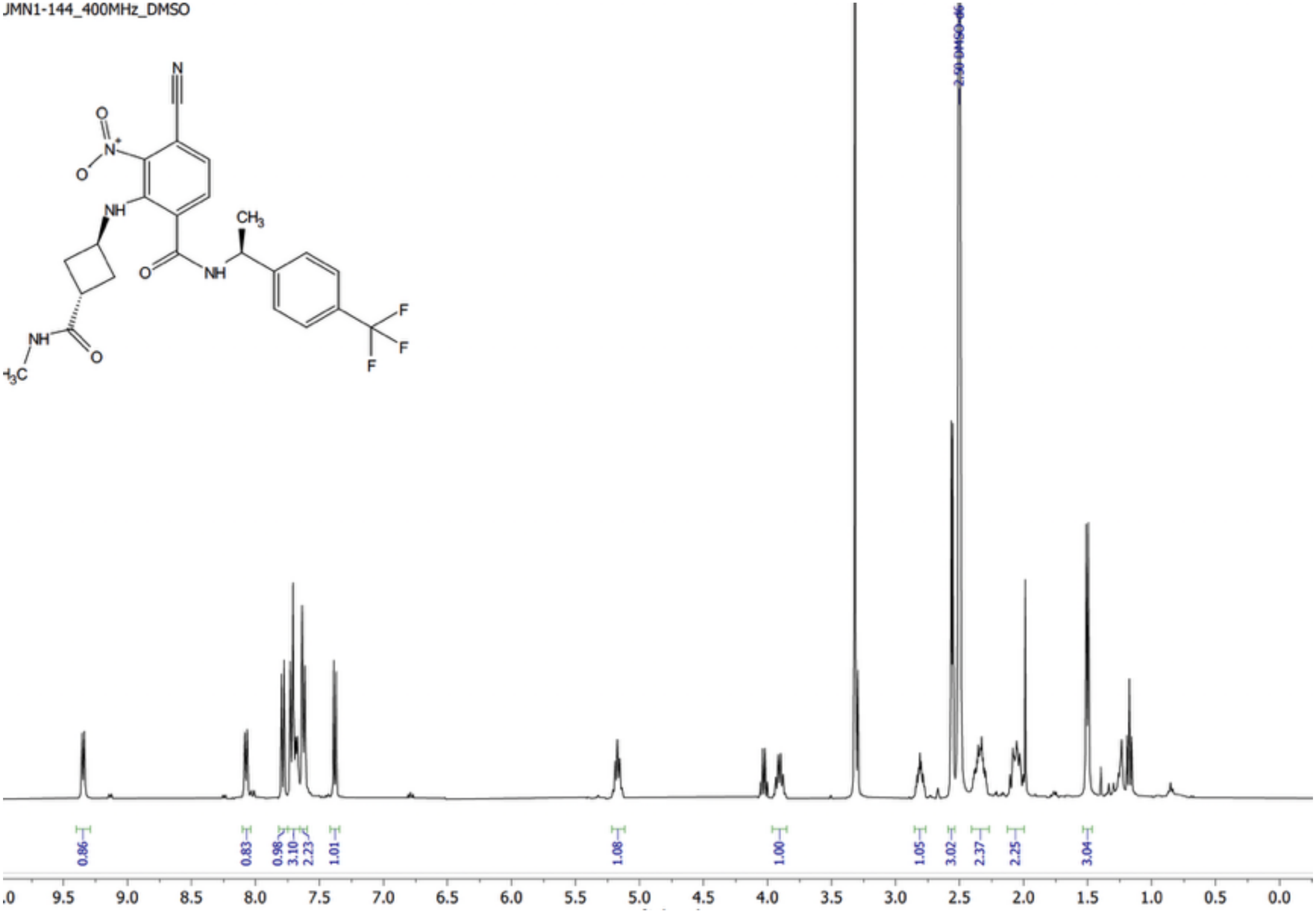

JMN1-144_400MHz_DMSO
N
O
N+
O
NH
CH3
O
NH
F
F
F
NH
O
H3C
2.50 DMSO-d6
0.86
0.83
0.98
3.10
2.23
1.01
1.08
1.00
1.05
3.02
2.37
2.25
3.04
.0 9.5 9.0 8.5 8.0 7.5 7.0 6.5 6.0 5.5 5.0 4.5 4.0 3.5 3.0 2.5 2.0 1.5 1.0 0.5 0.0

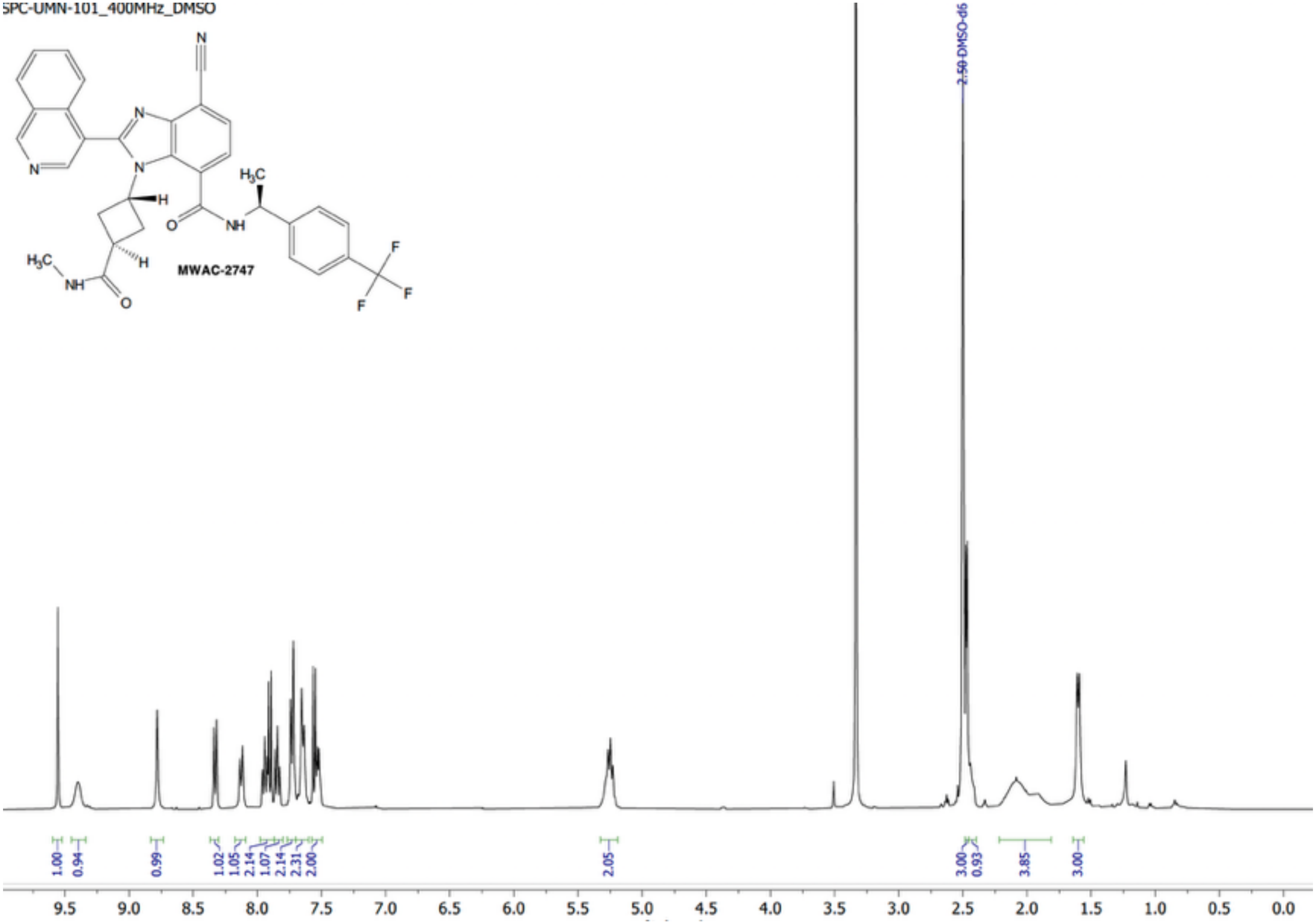

SPC-UMN-101_400MHz_DMSO
N
N
N
N
H
H
$H_3C$
O
NH
F
F
F
$H_3C$
NH
O
MWAC-2747
2.50 DMSO-d6
1.00
0.94
0.99
1.02
1.05
2.14
1.07
2.14
2.31
2.00
2.05
3.00
0.93
3.85
3.00
9.5 9.0 8.5 8.0 7.5 7.0 6.5 6.0 5.5 5.0 4.5 4.0 3.5 3.0 2.5 2.0 1.5 1.0 0.5 0.0

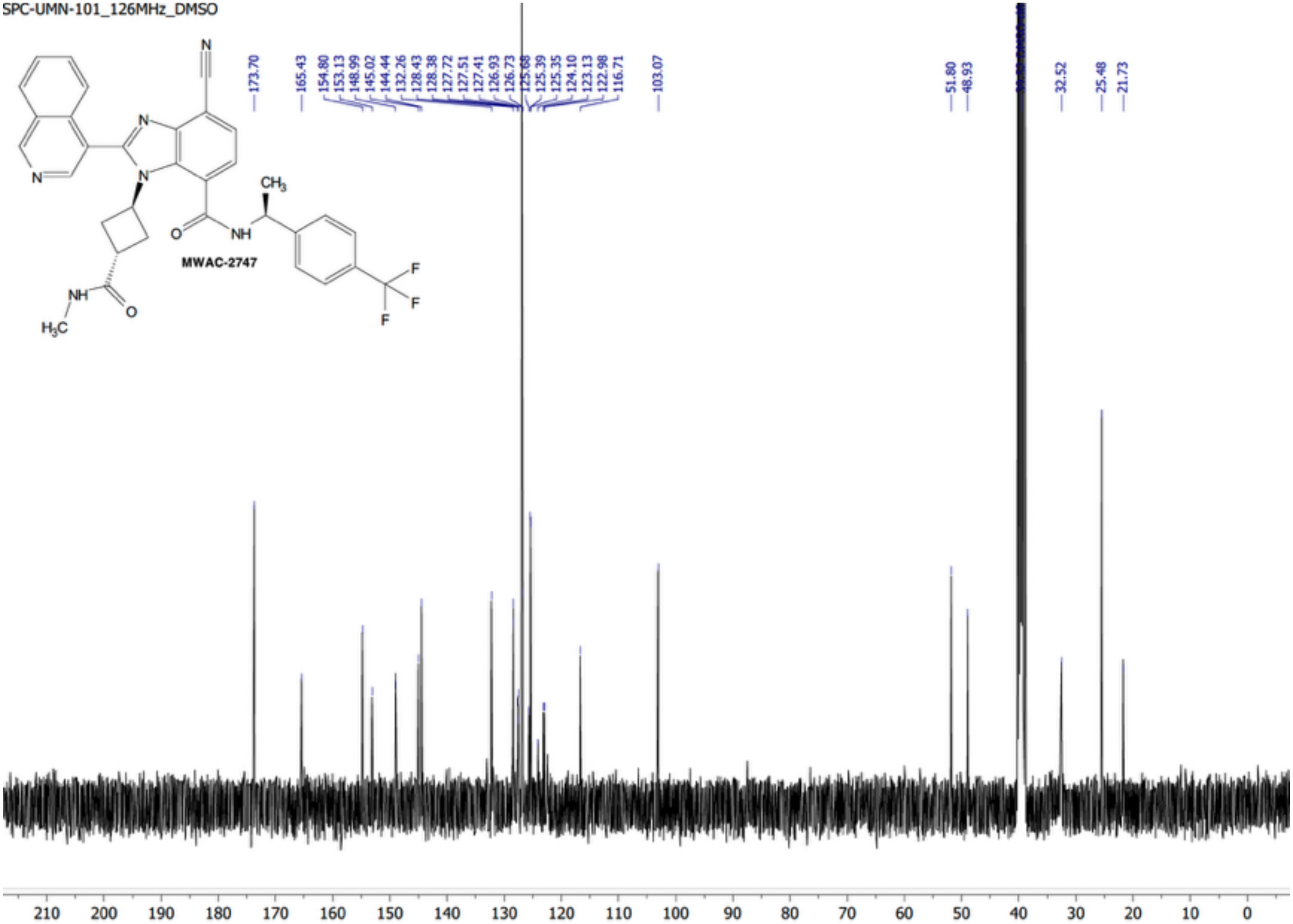

SPC-UMN-101_126MHz_DMSO
N
N
N
N
$CH_3$
O
NH
MWAC-2747
F
F
F
NH
O
$H_3C$
173.70
165.43
154.80
153.13
148.99
145.02
144.44
132.26
128.43
128.38
127.72
127.51
127.41
126.93
126.73
125.68
125.39
125.35
124.10
123.13
122.98
116.71
103.07
51.80
48.93
32.52
25.48
21.73
210 200 190 180 170 160 150 140 130 120 110 100 90 80 70 60 50 40 30 20 10 0

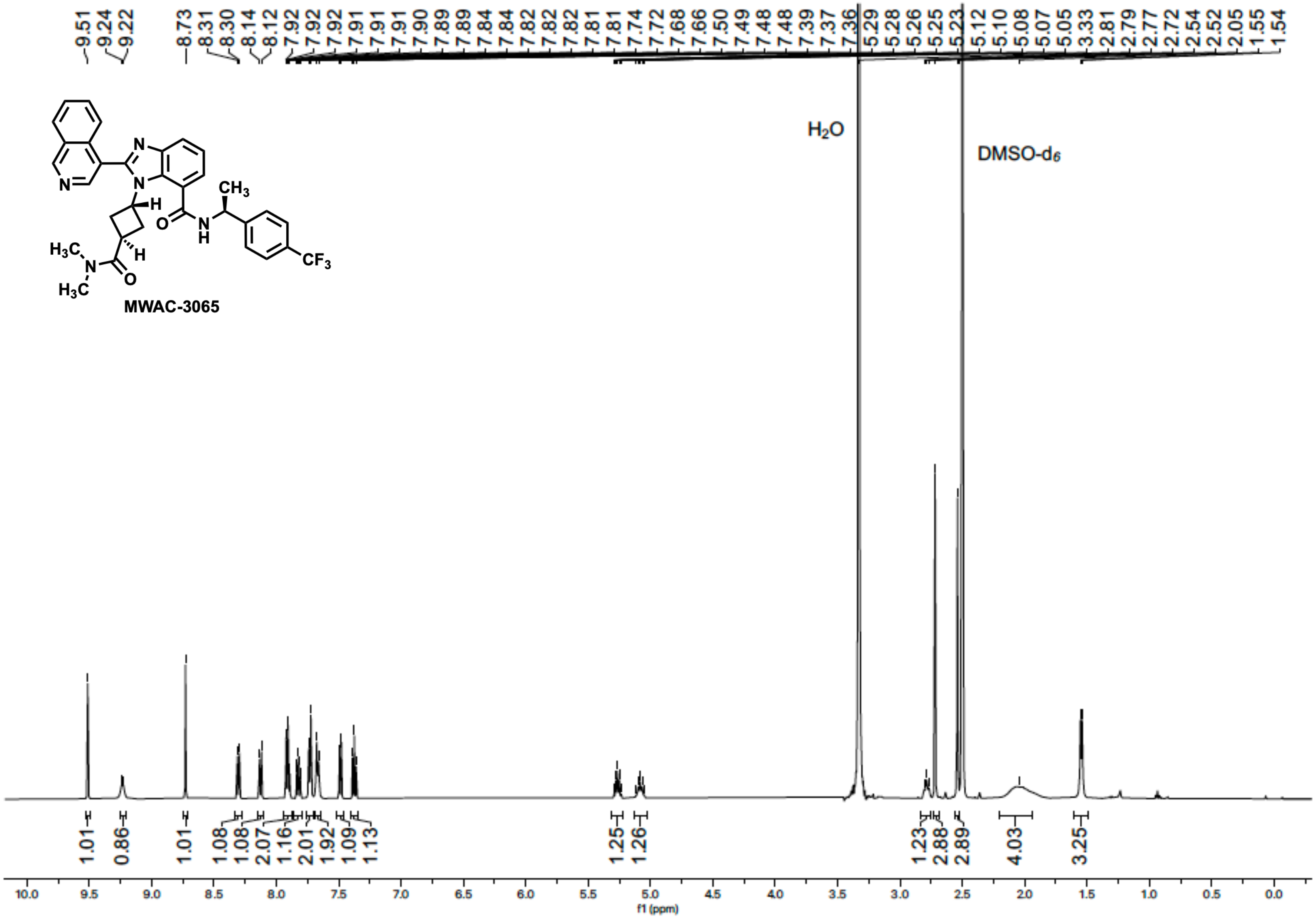

9.51 9.24 9.22 8.73 8.31 8.30 8.14 8.12 7.92 7.92 7.92 7.91 7.91 7.91 7.90 7.89 7.89 7.84 7.84 7.82 7.82 7.82 7.81 7.81 7.74 7.72 7.68 7.66 7.50 7.49 7.48 7.48 7.39 7.37 7.36 5.29 5.28 5.26 5.25 5.23 5.12 5.10 5.08 5.07 5.05 3.33 2.81 2.79 2.77 2.72 2.54 2.52 2.05 1.55 1.54
$H_2O$
DMSO-$d_6$
N
N
N
H
$CH_3$
O
N
H
$CF_3$
H
$H_3C$
N
$H_3C$
O
MWAC-3065
1.01 0.86 1.01 1.08 1.08 2.07 1.16 2.01 1.92 1.09 1.13 1.25 1.26 1.23 2.88 2.89 4.03 3.25
10.0 9.5 9.0 8.5 8.0 7.5 7.0 6.5 6.0 5.5 5.0 4.5 4.0 3.5 3.0 2.5 2.0 1.5 1.0 0.5 0.0
f1 (ppm)

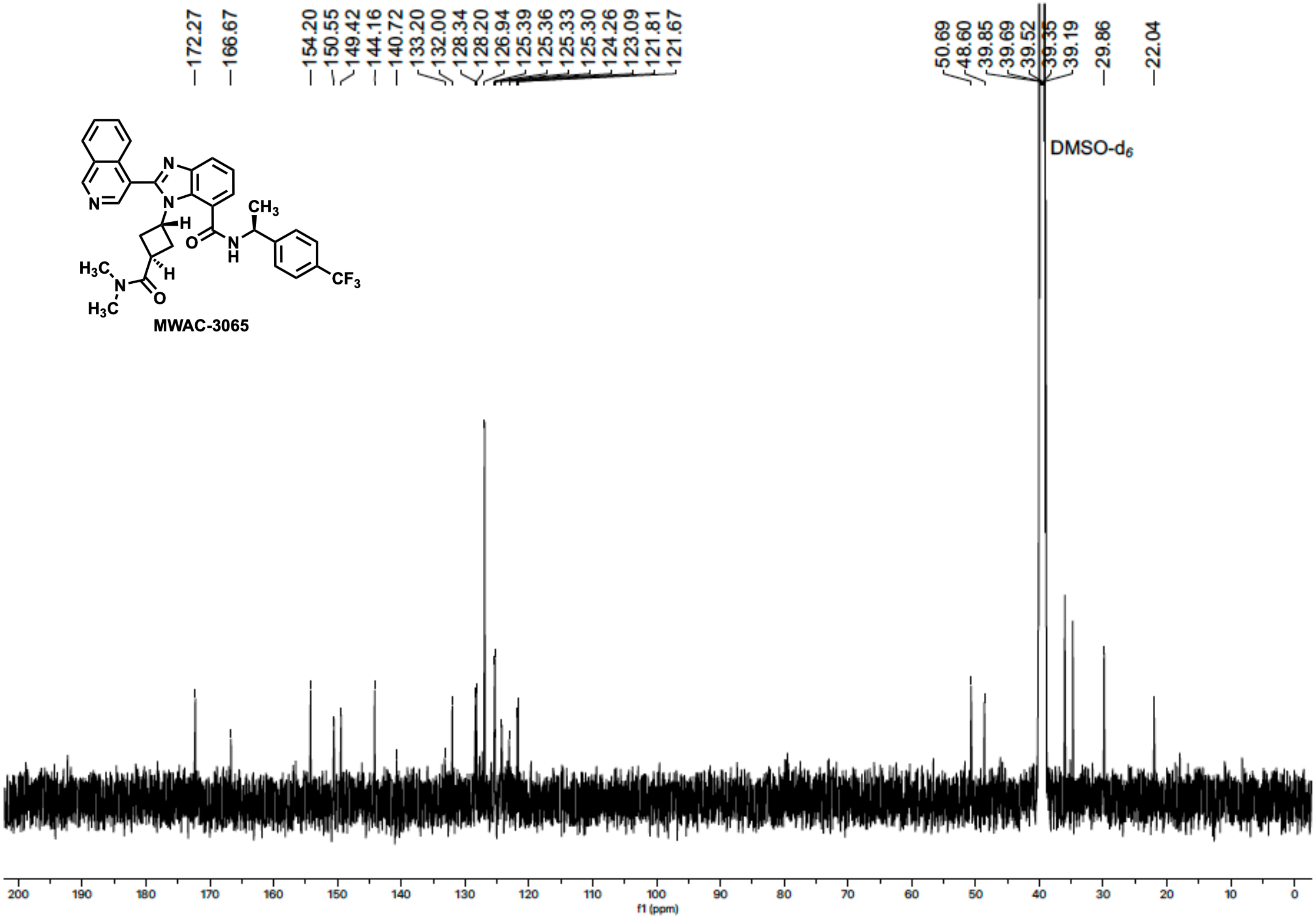

172.27
166.67
154.20
150.55
149.42
144.16
140.72
133.20
132.00
128.34
128.20
126.94
125.39
125.36
125.33
125.30
124.26
123.09
121.81
121.67
50.69
48.60
39.85
39.69
39.52
39.35
39.19
29.86
22.04
DMSO-$d_6$
N
N
N
H
O
N
H
$CH_3$
$CF_3$
H
$H_3C$
N
$H_3C$
O
MWAC-3065
200 190 180 170 160 150 140 130 120 110 100 90 80 70 60 50 40 30 20 10 0
f1 (ppm)

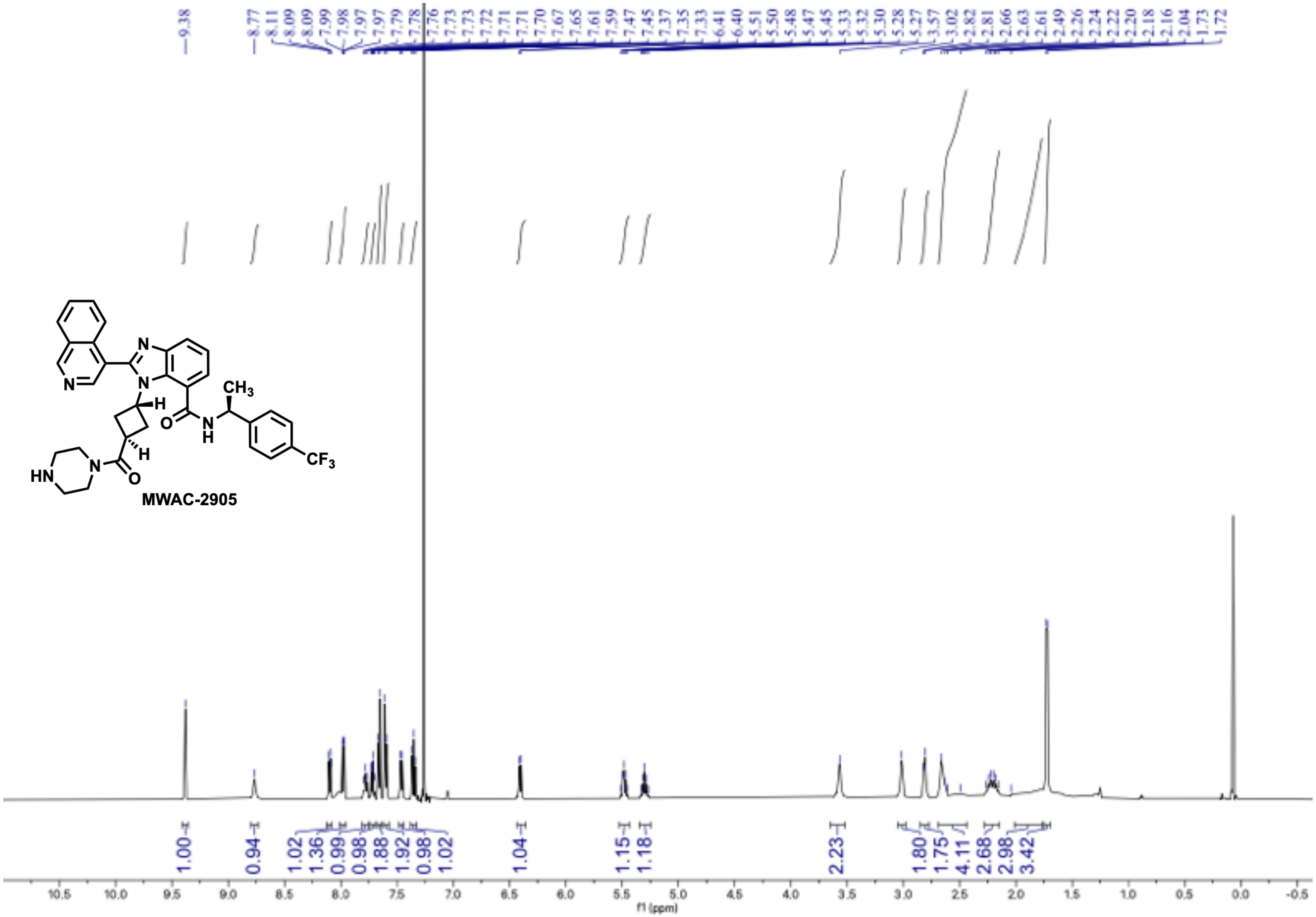

9.38 8.77 8.11 8.09 8.09 7.99 7.98 7.97 7.97 7.79 7.78 7.76 7.73 7.73 7.72 7.71 7.71 7.70 7.67 7.65 7.61 7.59 7.47 7.45 7.37 7.35 7.33 6.41 6.40 5.51 5.50 5.48 5.47 5.45 5.33 5.32 5.30 5.28 5.27 3.57 3.02 2.82 2.81 2.66 2.63 2.61 2.49 2.26 2.24 2.22 2.20 2.18 2.16 2.04 1.73 1.72
N
N
N
H
H
O
N
H
$CH_3$
$CF_3$
HN
N
O
MWAC-2905
1.00 0.94 1.02 1.36 0.99 0.98 1.88 1.92 0.98 1.02 1.04 1.15 1.18 2.23 1.80 1.75 4.11 2.68 2.98 3.42
10.5 10.0 9.5 9.0 8.5 8.0 7.5 7.0 6.5 6.0 5.5 5.0 4.5 4.0 3.5 3.0 2.5 2.0 1.5 1.0 0.5 0.0 -0.5
f1 (ppm)

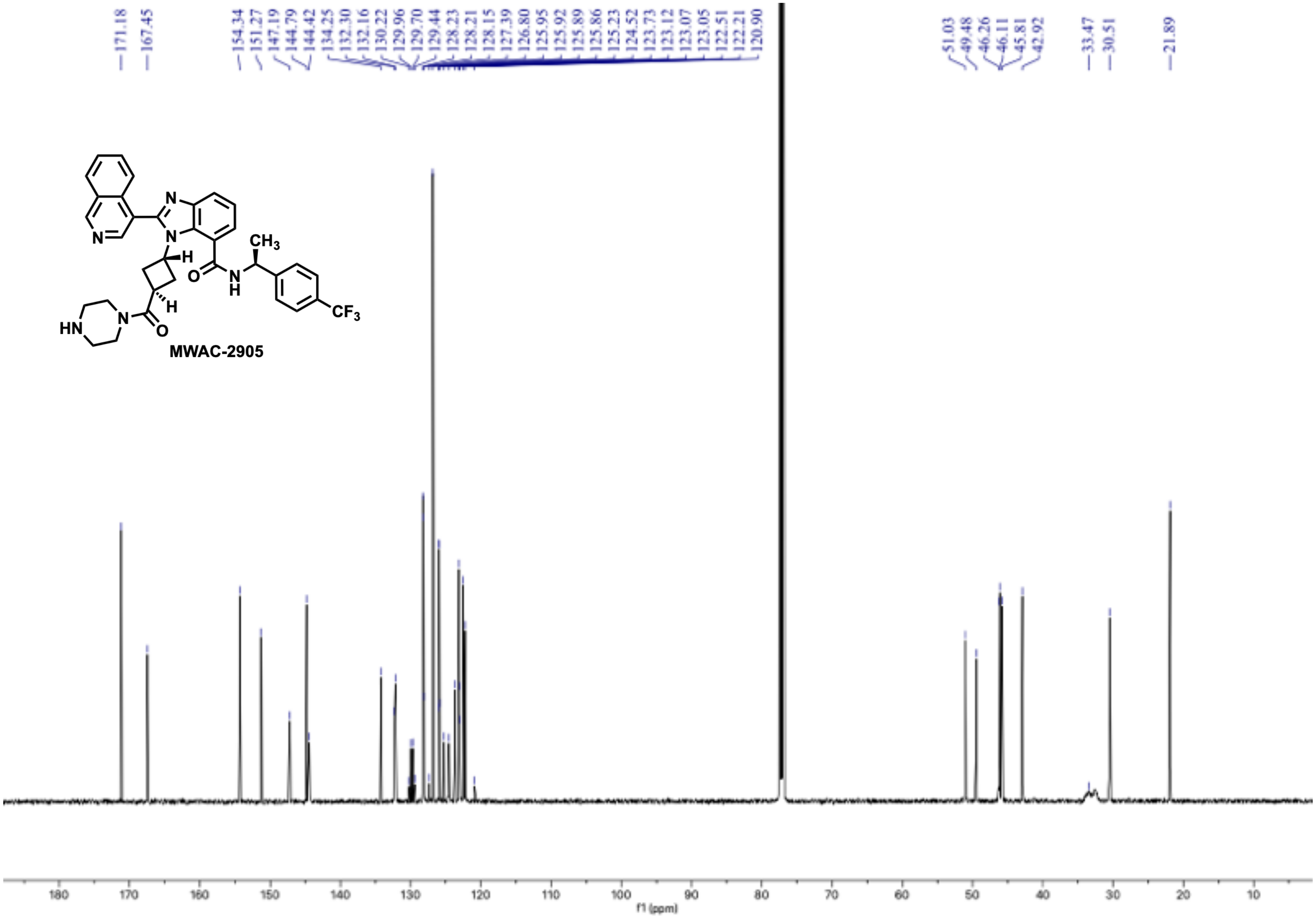

171.18
167.45
154.34
151.27
147.19
144.79
144.42
134.25
132.30
132.16
130.22
129.96
129.70
129.44
128.23
128.21
128.15
127.39
126.80
125.95
125.92
125.89
125.86
125.23
124.52
123.73
123.12
123.07
123.05
122.51
122.21
120.90
51.03
49.48
46.26
46.11
45.81
42.92
33.47
30.51
21.89
N
N
N
CH$_3$
H
O
N
H
H
CF$_3$
N
HN
O
MWAC-2905
180
170
160
150
140
130
120
110
100
90
80
70
60
50
40
30
20
10
f1 (ppm)

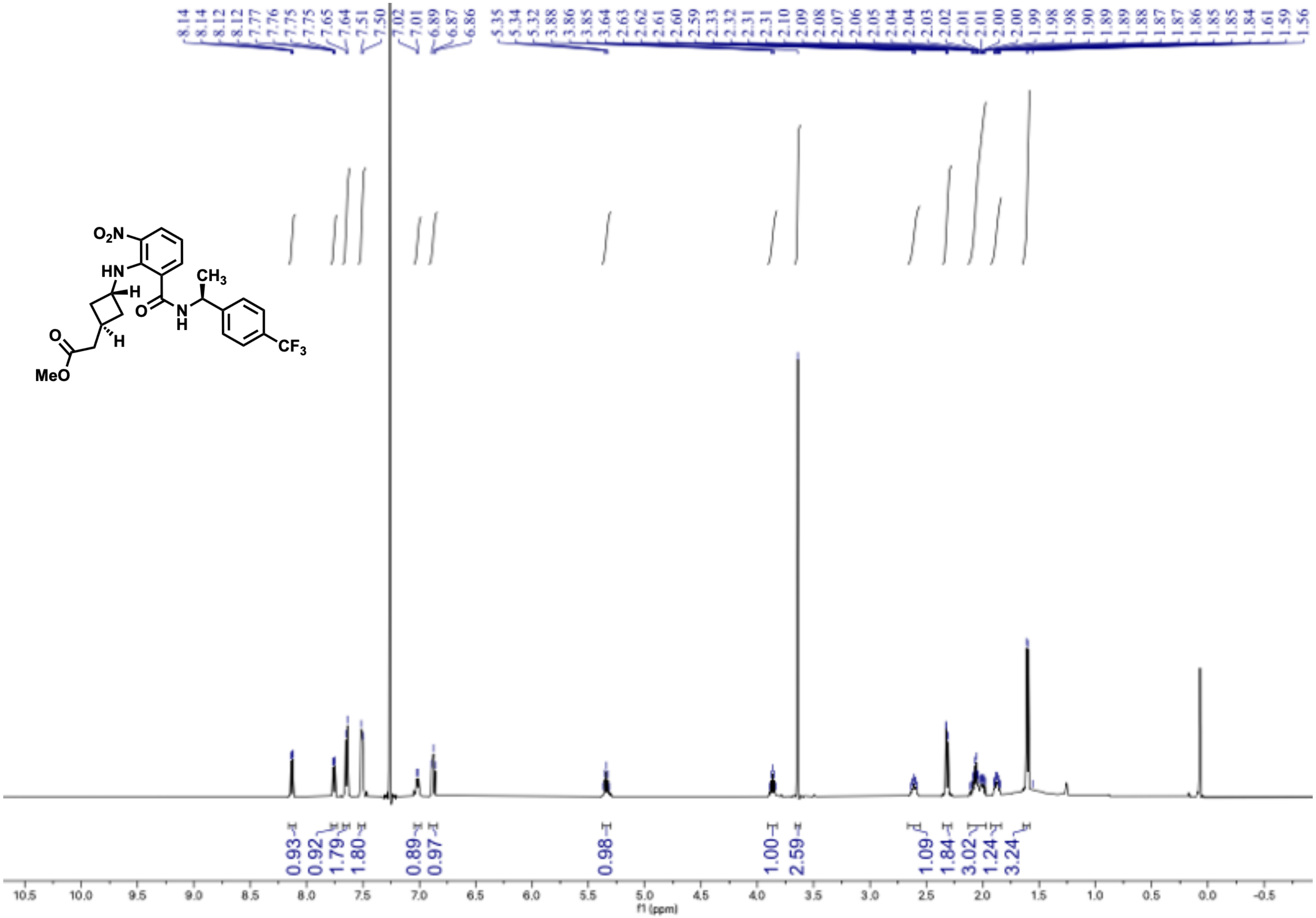

8.14 8.14 8.12 8.12 7.77 7.76 7.75 7.75 7.65 7.64 7.51 7.50 7.02 7.01 6.89 6.87 6.86
5.35 5.34 5.32 3.88 3.86 3.85 3.64 2.63 2.62 2.61 2.60 2.59 2.33 2.32 2.31 2.31 2.10 2.09 2.08 2.07 2.06 2.05 2.04 2.04 2.03 2.02 2.01 2.01 2.00 2.00 1.99 1.98 1.98 1.90 1.89 1.89 1.88 1.87 1.87 1.86 1.85 1.85 1.84 1.61 1.59 1.56
$O_2N$
HN
H
$CH_3$
O
N
H
$CF_3$
H
O
MeO
0.93 0.92 1.79 1.80 0.89 0.97 0.98 1.00 2.59 1.09 1.84 3.02 1.24 3.24
10.5 10.0 9.5 9.0 8.5 8.0 7.5 7.0 6.5 6.0 5.5 5.0 4.5 4.0 3.5 3.0 2.5 2.0 1.5 1.0 0.5 0.0 -0.5
f1 (ppm)

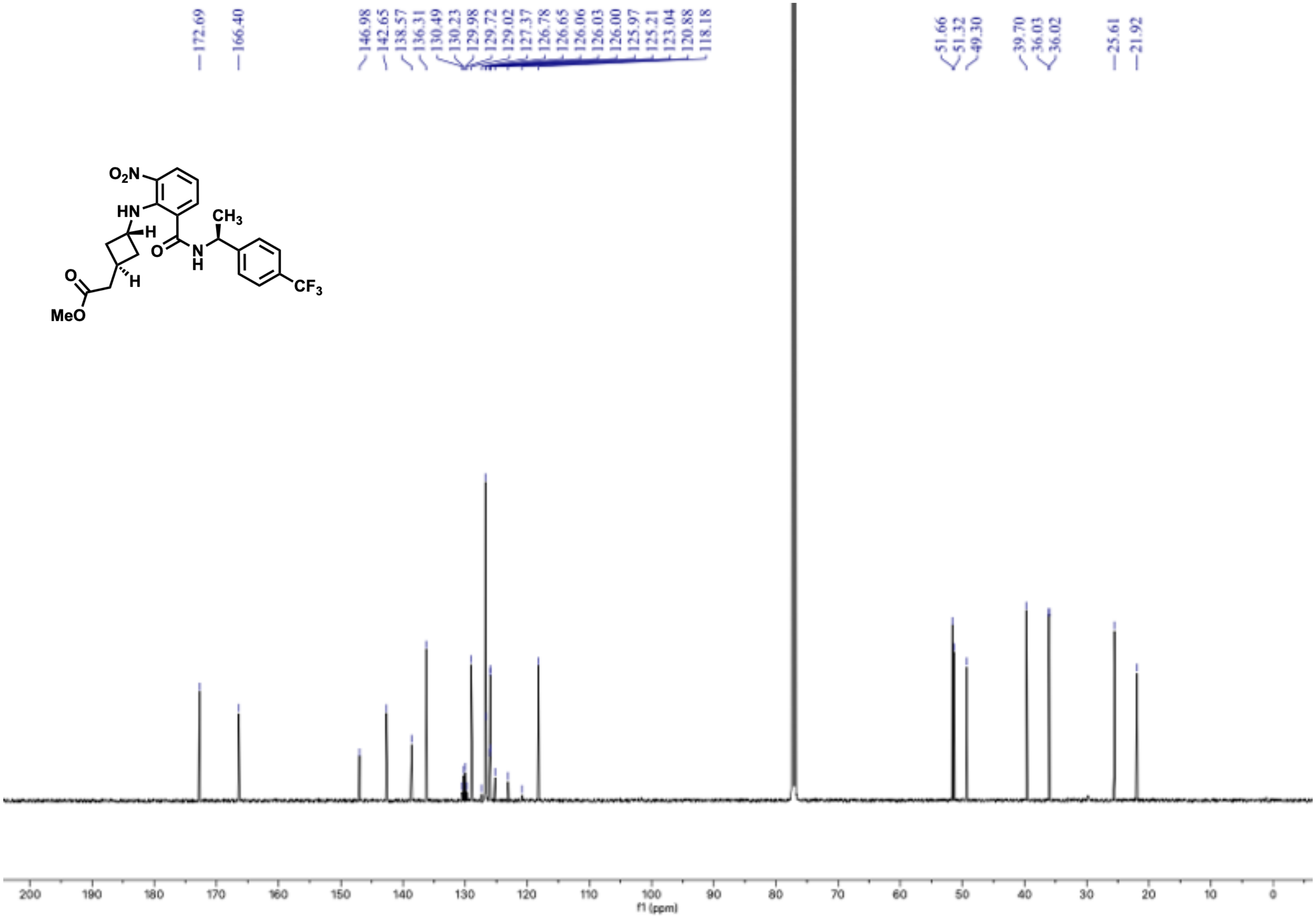

172.69
166.40
146.98
142.65
138.57
136.31
130.49
130.23
129.98
129.72
129.02
127.37
126.78
126.65
126.06
126.03
126.00
125.97
125.21
123.04
120.88
118.18
51.66
51.32
49.30
39.70
36.03
36.02
25.61
21.92
$O_2N$
HN
H
$CH_3$
O
N
H
$CF_3$
H
O
MeO
200 190 180 170 160 150 140 130 120 110 100 90 80 70 60 50 40 30 20 10 0
f1 (ppm)

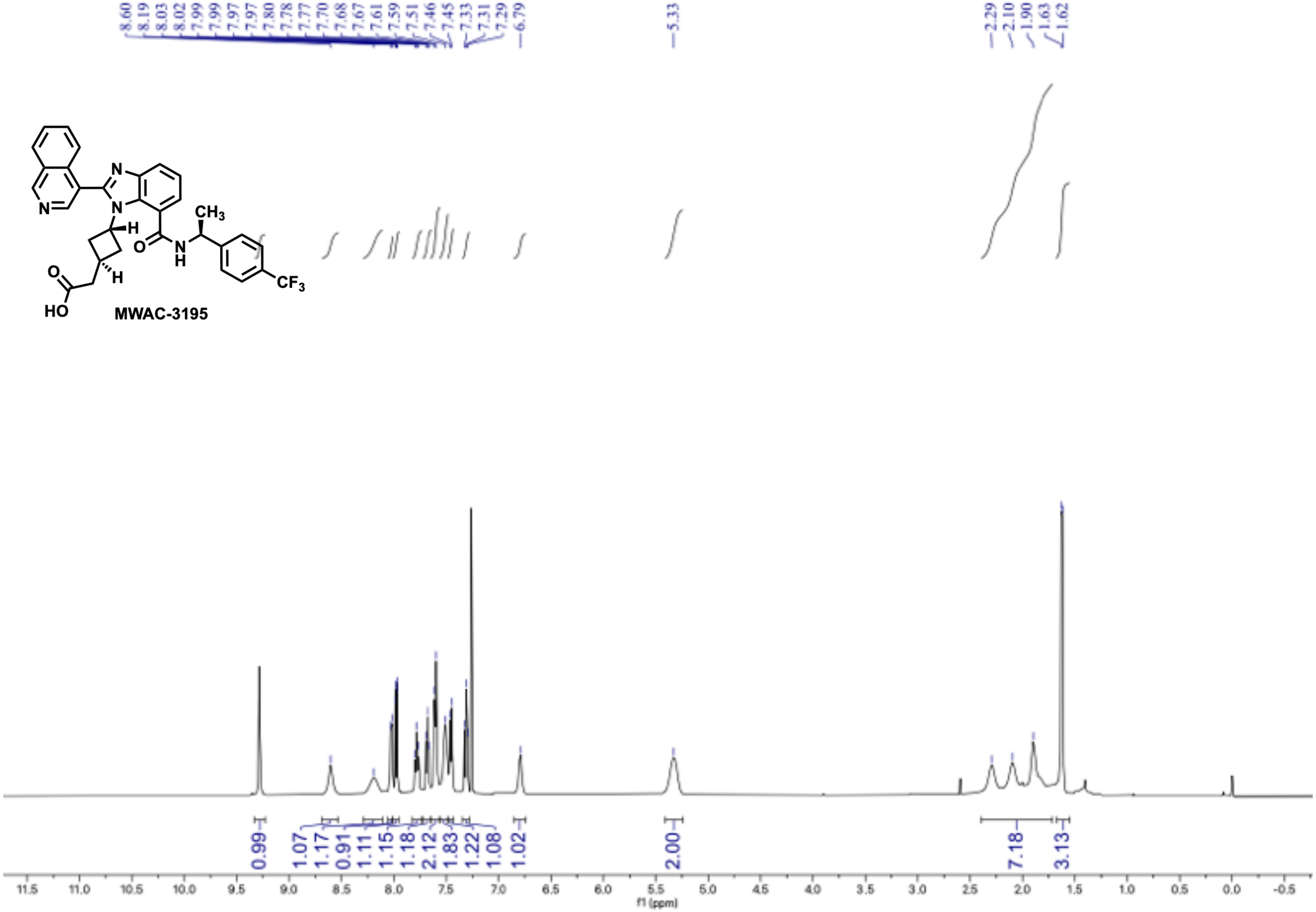

8.60
8.19
8.03
8.02
7.99
7.99
7.97
7.97
7.80
7.78
7.77
7.70
7.68
7.67
7.61
7.59
7.51
7.46
7.45
7.33
7.31
7.29
6.79
5.33
2.29
2.10
1.90
1.63
1.62
N
N
N
H
$CH_3$
O
N
H
$CF_3$
H
O
HO
MWAC-3195
0.99
1.07
1.17
0.91
1.11
1.15
1.18
2.12
1.83
1.22
1.08
1.02
2.00
7.18
3.13
11.5 11.0 10.5 10.0 9.5 9.0 8.5 8.0 7.5 7.0 6.5 6.0 5.5 5.0 4.5 4.0 3.5 3.0 2.5 2.0 1.5 1.0 0.5 0.0 -0.5
f1 (ppm)

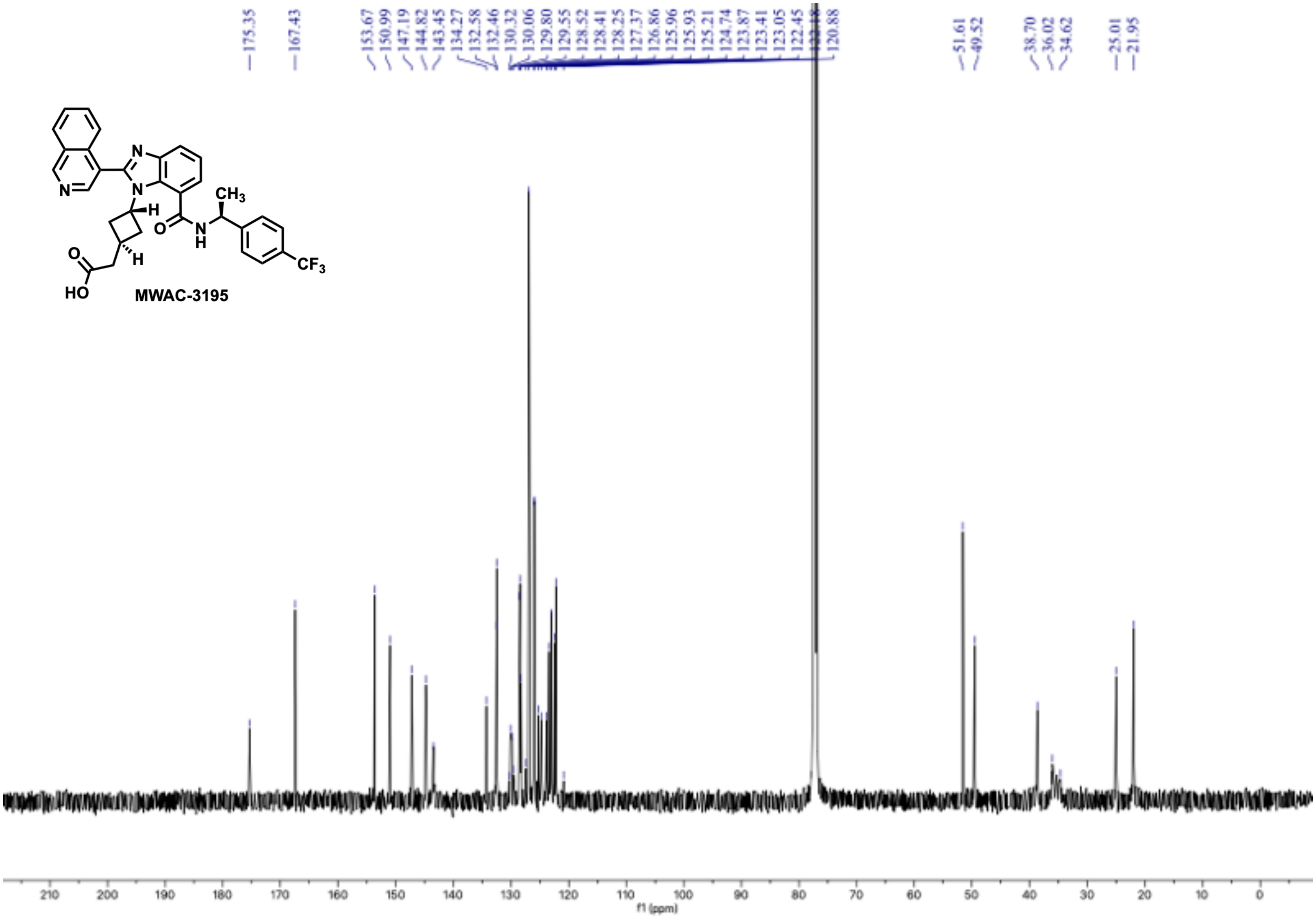

175.35
167.43
153.67
150.99
147.19
144.82
143.45
134.27
132.58
132.46
130.32
130.06
129.80
129.55
128.52
128.41
128.25
127.37
126.86
125.96
125.93
125.21
124.74
123.87
123.41
123.05
122.45
122.18
120.88
51.61
49.52
38.70
36.02
34.62
25.01
21.95
N
N
N
H
O
N
H
$CH_3$
$CF_3$
H
O
HO
MWAC-3195
210 200 190 180 170 160 150 140 130 120 110 100 90 80 70 60 50 40 30 20 10 0
f1 (ppm)

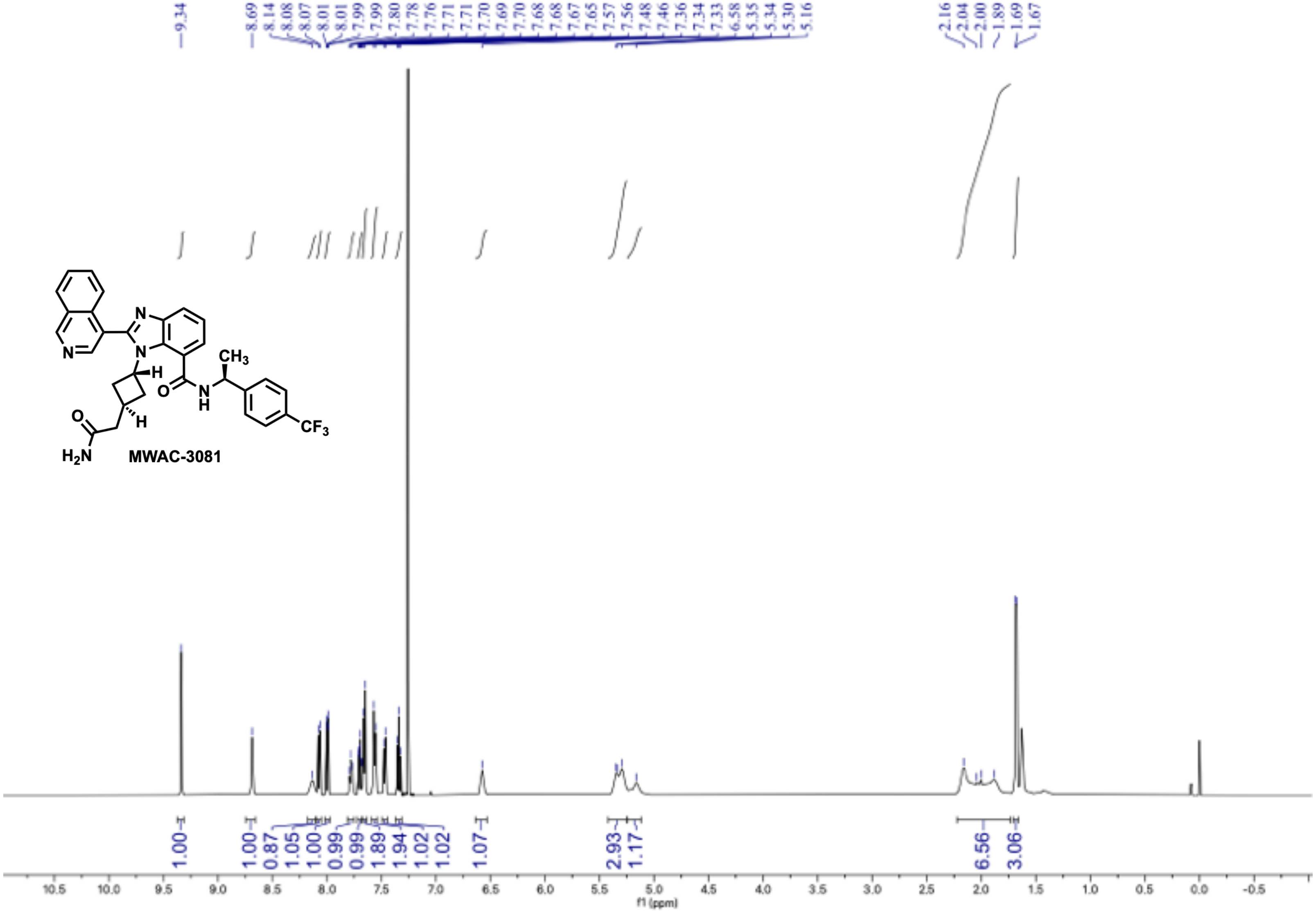

9.34
8.69
8.14
8.08
8.07
8.01
8.01
7.99
7.99
7.80
7.78
7.76
7.71
7.71
7.70
7.69
7.70
7.68
7.68
7.67
7.65
7.57
7.56
7.48
7.46
7.36
7.34
7.33
6.58
5.35
5.34
5.30
5.16
2.16
2.04
2.00
1.89
1.69
1.67
N
N
N
H
$CH_3$
O
N
H
$CF_3$
H
O
$H_2N$
MWAC-3081
1.00
1.00
0.87
1.05
1.00
0.99
0.99
1.89
1.94
1.02
1.02
1.07
2.93
1.17
6.56
3.06
10.5 10.0 9.5 9.0 8.5 8.0 7.5 7.0 6.5 6.0 5.5 5.0 4.5 4.0 3.5 3.0 2.5 2.0 1.5 1.0 0.5 0.0 -0.5
f1 (ppm)

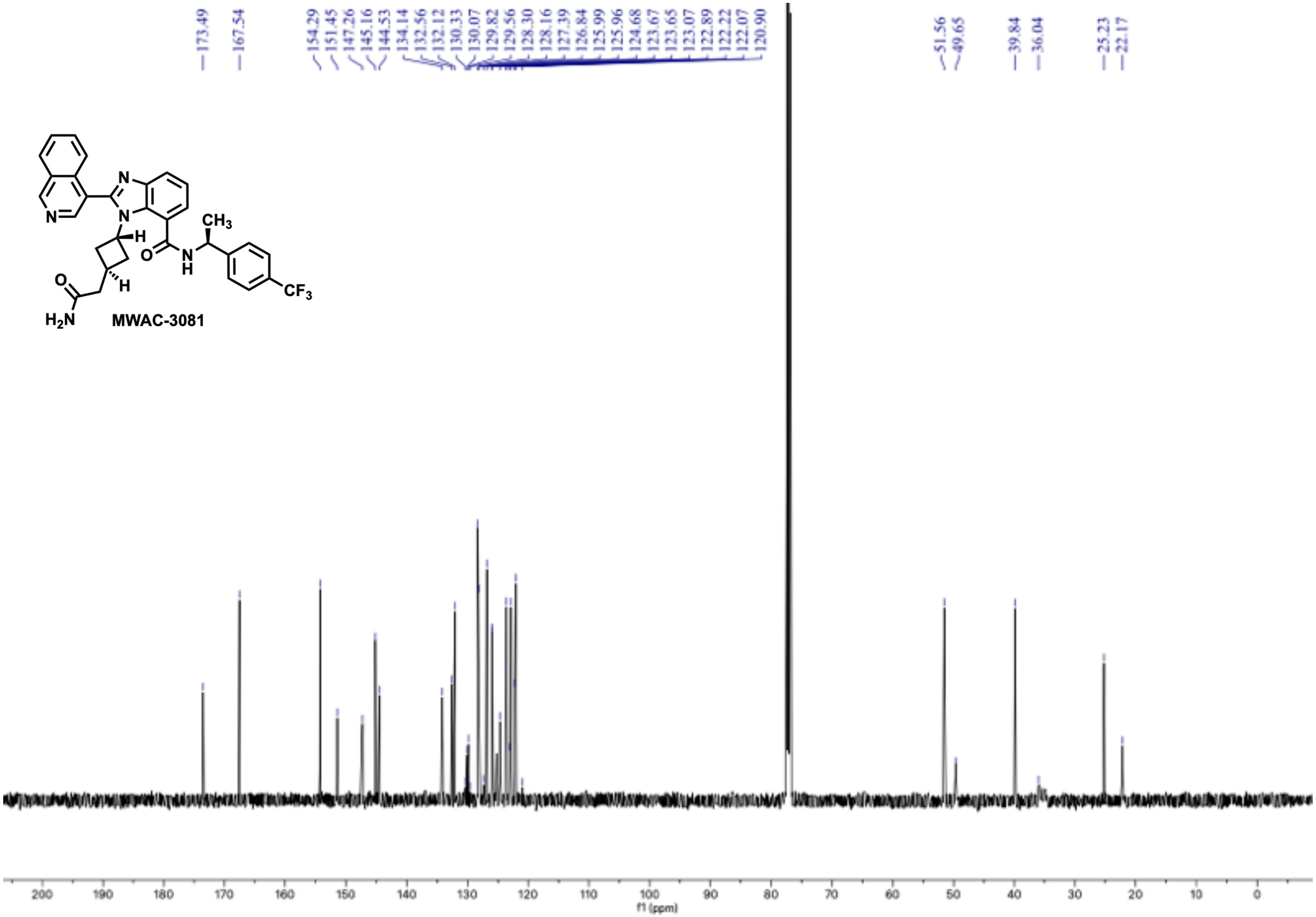

173.49
167.54
154.29
151.45
147.26
145.16
144.53
134.14
132.56
132.12
130.33
130.07
129.82
129.56
128.30
128.16
127.39
126.84
125.99
125.96
124.68
123.67
123.65
123.07
122.89
122.22
122.07
120.90
51.56
49.65
39.84
36.04
25.23
22.17
N
N
N
H
H
O
N
H
$CH_3$
$CF_3$
O
$H_2N$
MWAC-3081
200 190 180 170 160 150 140 130 120 110 100 90 80 70 60 50 40 30 20 10 0
f1 (ppm)

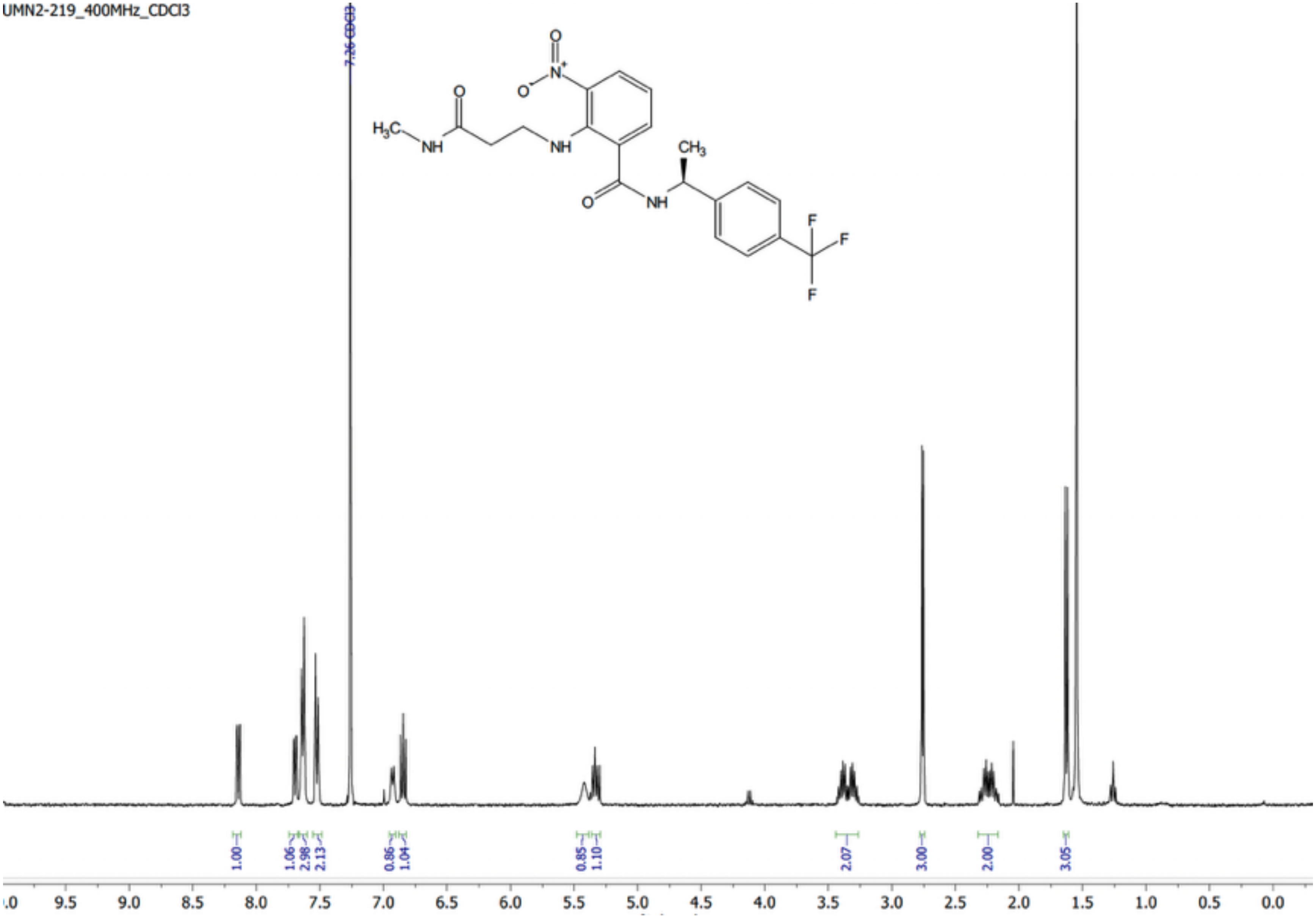

UMN2-219_400MHz_CDCl3
7.26 CDCl3
O
$N^+$
$O^-$
O
$H_3C$
NH
NH
$CH_3$
O
NH
F
F
F
1.00
1.06
2.98
2.13
0.86
1.04
0.85
1.10
2.07
3.00
2.00
3.05
9.5
9.0
8.5
8.0
7.5
7.0
6.5
6.0
5.5
5.0
4.5
4.0
3.5
3.0
2.5
2.0
1.5
1.0
0.5
0.0

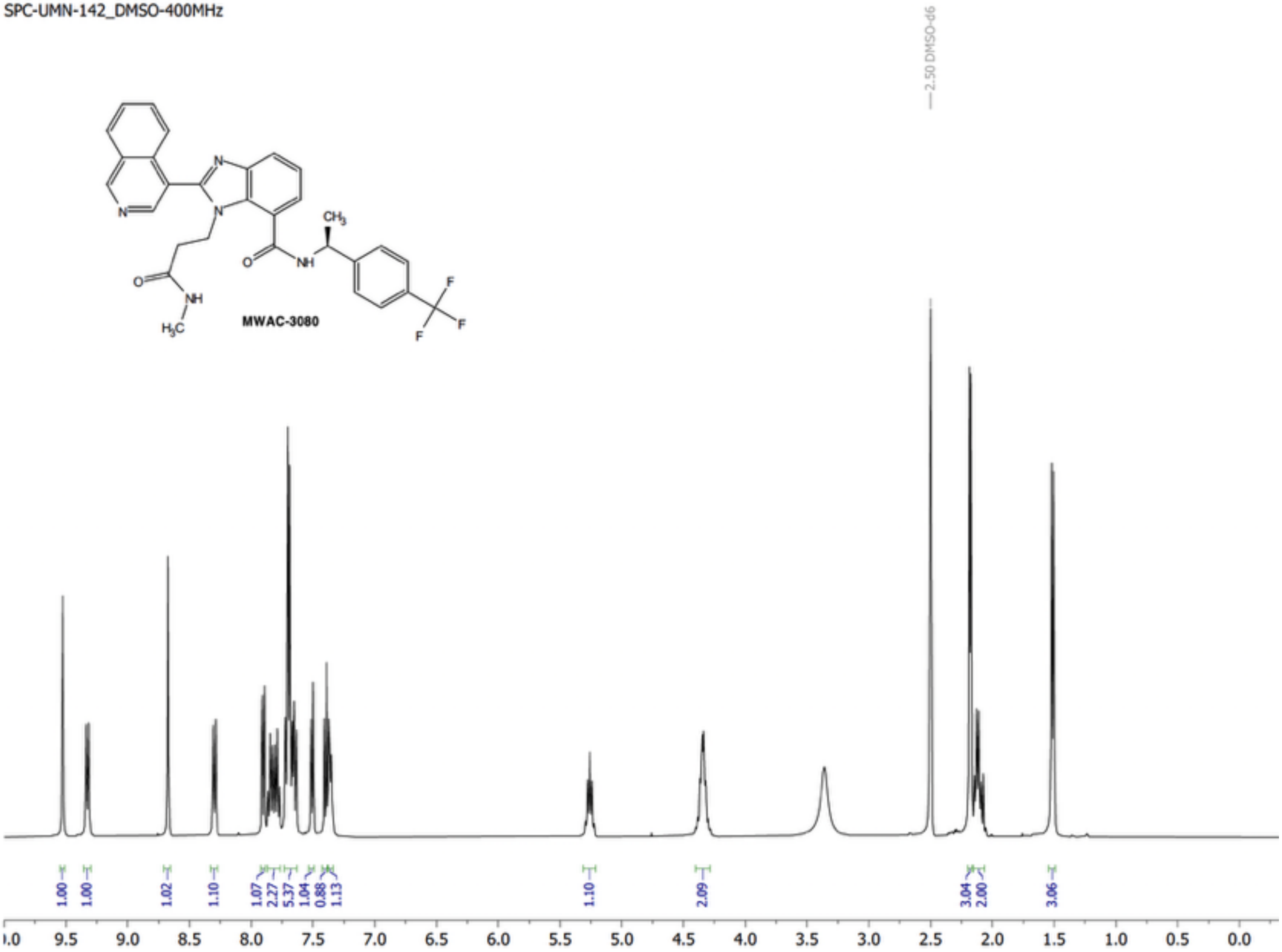

SPC-UMN-142_DMSO-400MHz
2.50 DMSO-d6
N
N
N
O
NH
CH₃
O
NH
H₃C
F
F
F
MWAC-3080
1.00
1.00
1.02
1.10
1.07
2.27
5.37
1.04
0.88
1.13
1.10
2.09
3.04
2.00
3.06
9.5
9.0
8.5
8.0
7.5
7.0
6.5
6.0
5.5
5.0
4.5
4.0
3.5
3.0
2.5
2.0
1.5
1.0
0.5
0.0

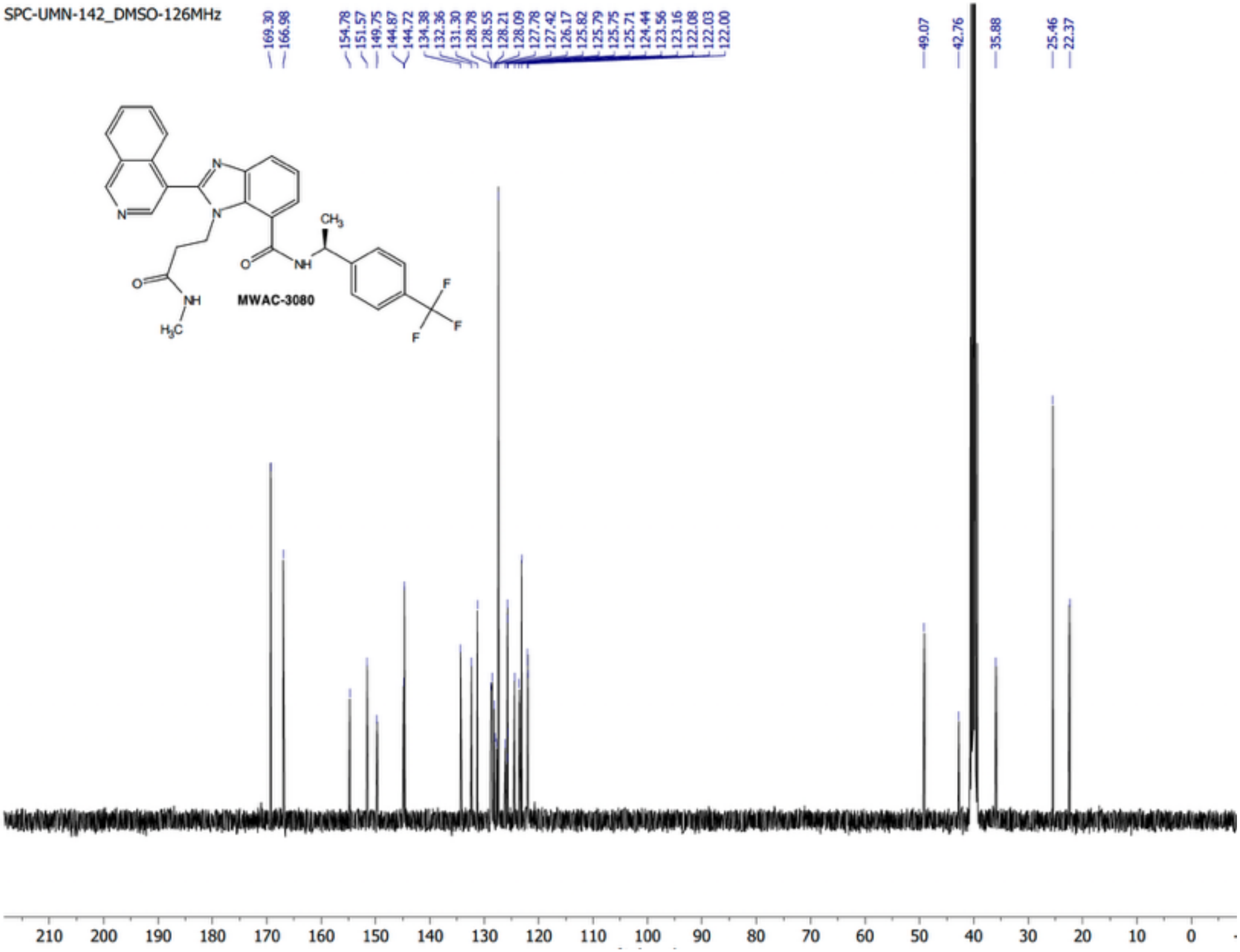

SPC-UMN-142_DMSO-126MHz
169.30
166.98
154.78
151.57
149.75
144.87
144.72
134.38
132.36
131.30
128.78
128.55
128.21
128.09
127.78
127.42
126.17
125.82
125.79
125.75
125.71
124.44
123.56
123.16
122.08
122.03
122.00
49.07
42.76
35.88
25.46
22.37
N
N
N
O
NH
$CH_3$
O
NH
$H_3C$
F
F
F
MWAC-3080
210 200 190 180 170 160 150 140 130 120 110 100 90 80 70 60 50 40 30 20 10 0

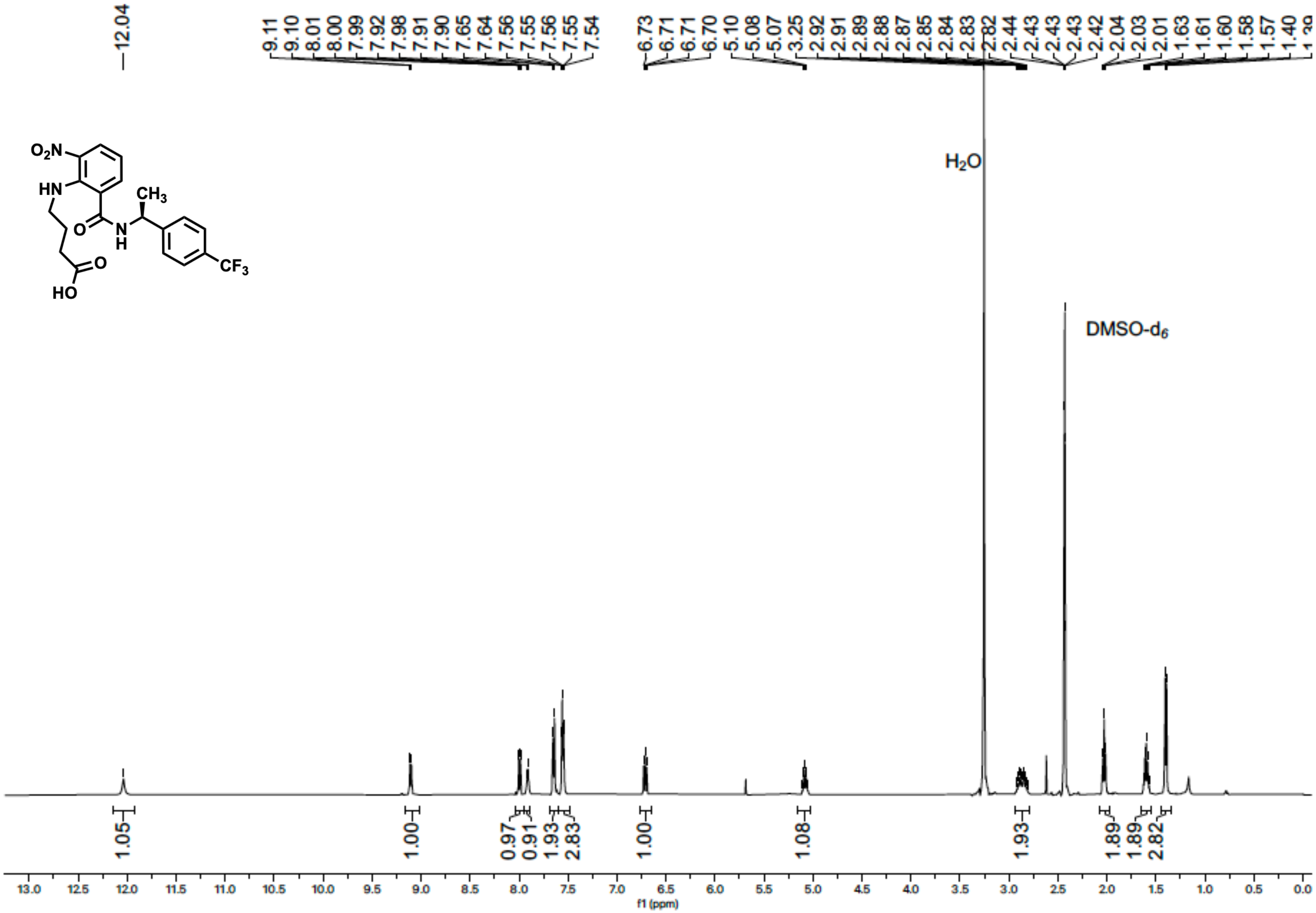

12.04
9.11
9.10
8.01
8.00
7.99
7.92
7.98
7.91
7.90
7.65
7.64
7.56
7.55
7.56
7.55
7.54
6.73
6.71
6.71
6.70
5.10
5.08
5.07
3.25
2.92
2.91
2.89
2.88
2.87
2.85
2.84
2.83
2.82
2.44
2.43
2.43
2.43
2.42
2.04
2.03
2.01
1.63
1.61
1.60
1.58
1.57
1.40
1.39
$O_2N$
HN
$CH_3$
O
N
H
$CF_3$
O
HO
$H_2O$
DMSO-$d_6$
1.05
1.00
0.97
0.91
1.93
2.83
1.00
1.08
1.93
1.89
1.89
2.82
13.0 12.5 12.0 11.5 11.0 10.5 10.0 9.5 9.0 8.5 8.0 7.5 7.0 6.5 6.0 5.5 5.0 4.5 4.0 3.5 3.0 2.5 2.0 1.5 1.0 0.5 0.0
f1 (ppm)

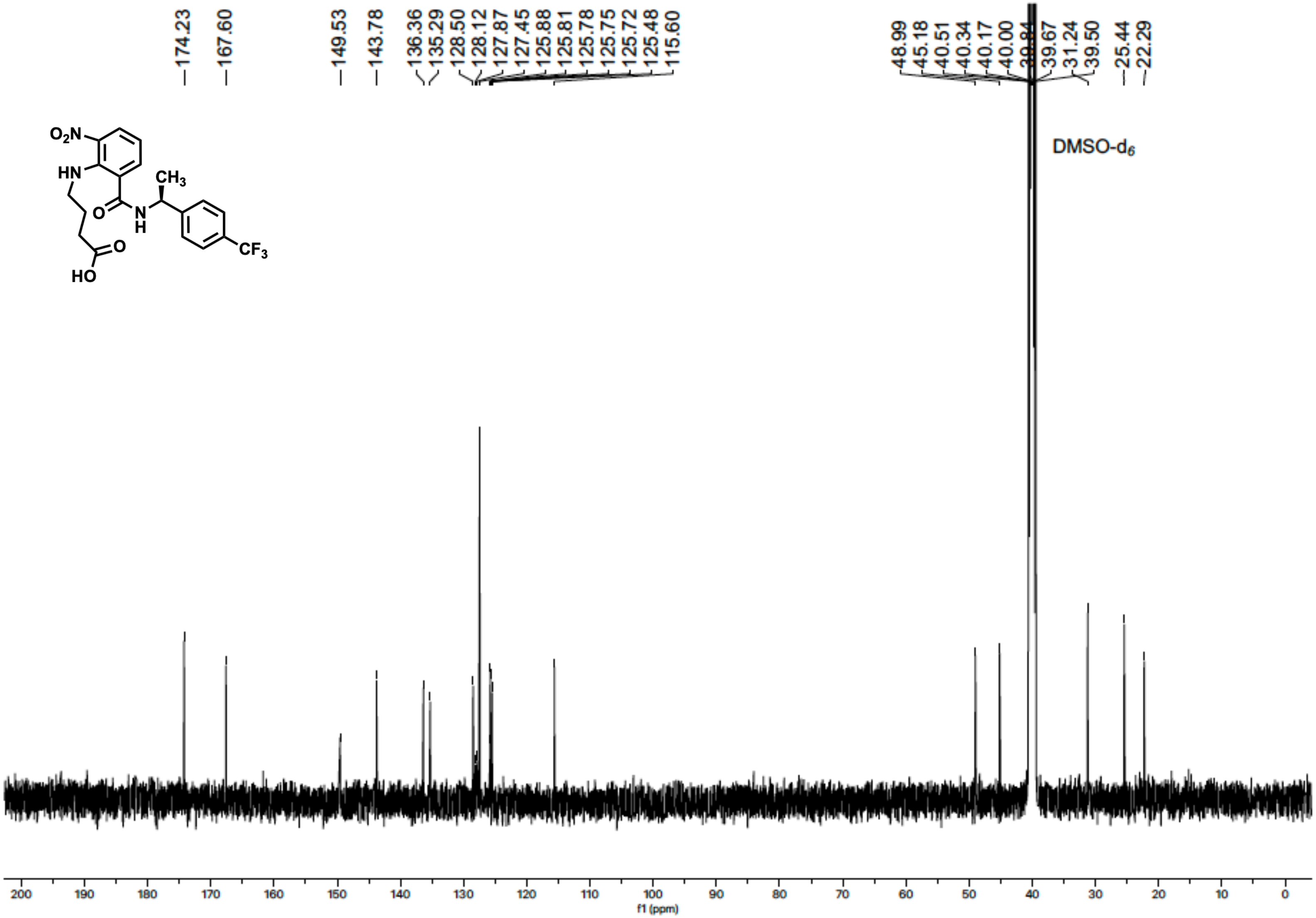

174.23
167.60
149.53
143.78
136.36
135.29
128.50
128.12
127.87
127.45
125.88
125.81
125.78
125.75
125.72
125.48
115.60
48.99
45.18
40.51
40.34
40.17
40.00
39.84
39.67
31.24
39.50
25.44
22.29
$O_2N$
HN
$CH_3$
O
N
H
$CF_3$
O
HO
DMSO-$d_6$
200 190 180 170 160 150 140 130 120 110 100 90 80 70 60 50 40 30 20 10 0
f1 (ppm)

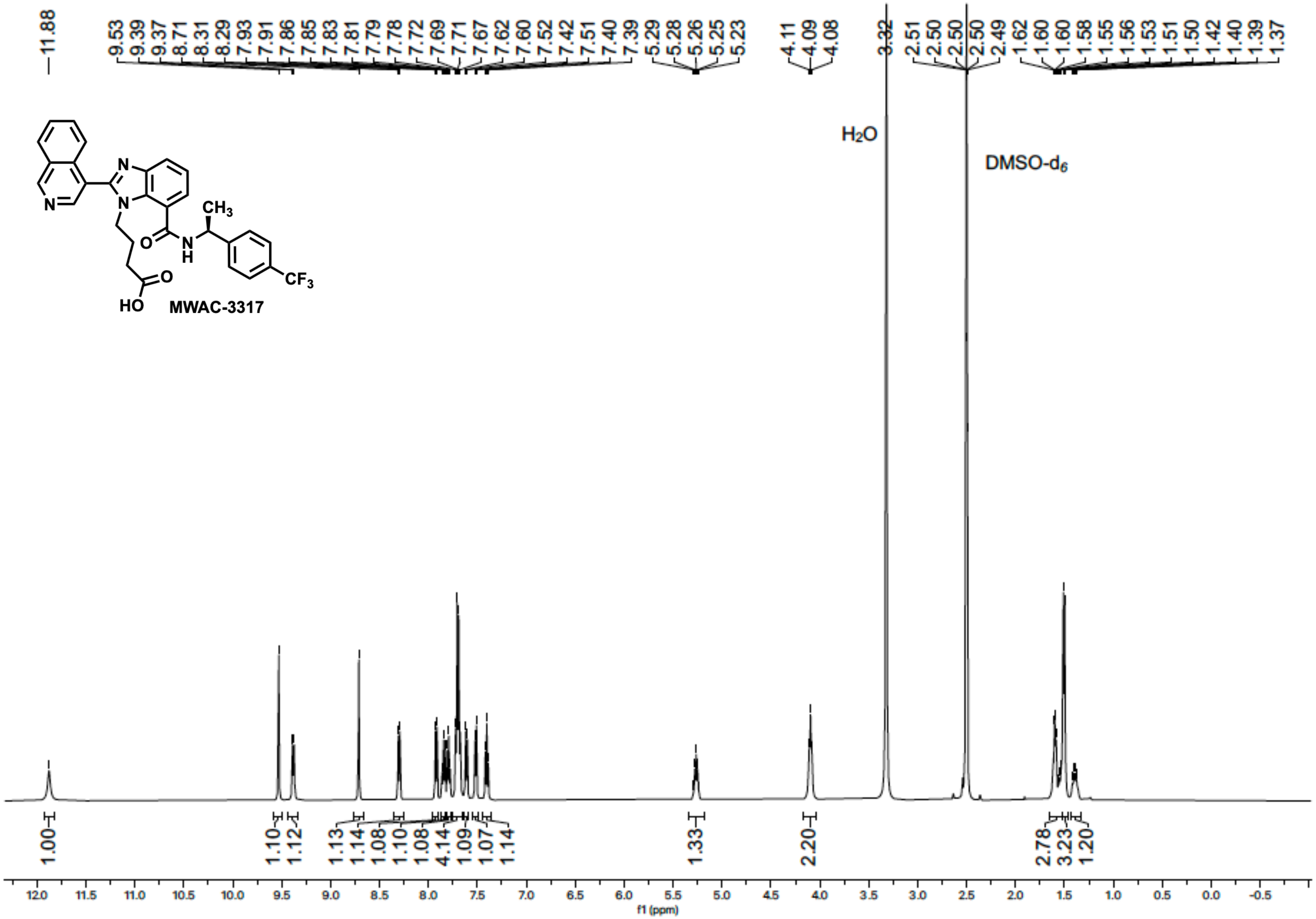

11.88
9.53 9.39 9.37 8.71 8.31 8.29 7.93 7.91 7.86 7.85 7.83 7.81 7.79 7.78 7.72 7.69 7.71 7.67 7.62 7.60 7.52 7.42 7.51 7.40 7.39
5.29 5.28 5.26 5.25 5.23
4.11 4.09 4.08
3.32
2.51 2.50 2.50 2.50 2.49
1.62 1.60 1.60 1.58 1.55 1.56 1.53 1.51 1.50 1.42 1.40 1.39 1.37
$H_2O$
DMSO-$d_6$
N
N
N
$CH_3$
O
N
H
$CF_3$
O
HO
MWAC-3317
1.00
1.10 1.12
1.13 1.14 1.08 1.10 1.08 4.14 1.09 1.07 1.14
1.33
2.20
2.78 3.23 1.20
12.0 11.5 11.0 10.5 10.0 9.5 9.0 8.5 8.0 7.5 7.0 6.5 6.0 5.5 5.0 4.5 4.0 3.5 3.0 2.5 2.0 1.5 1.0 0.5 0.0 -0.5
f1 (ppm)

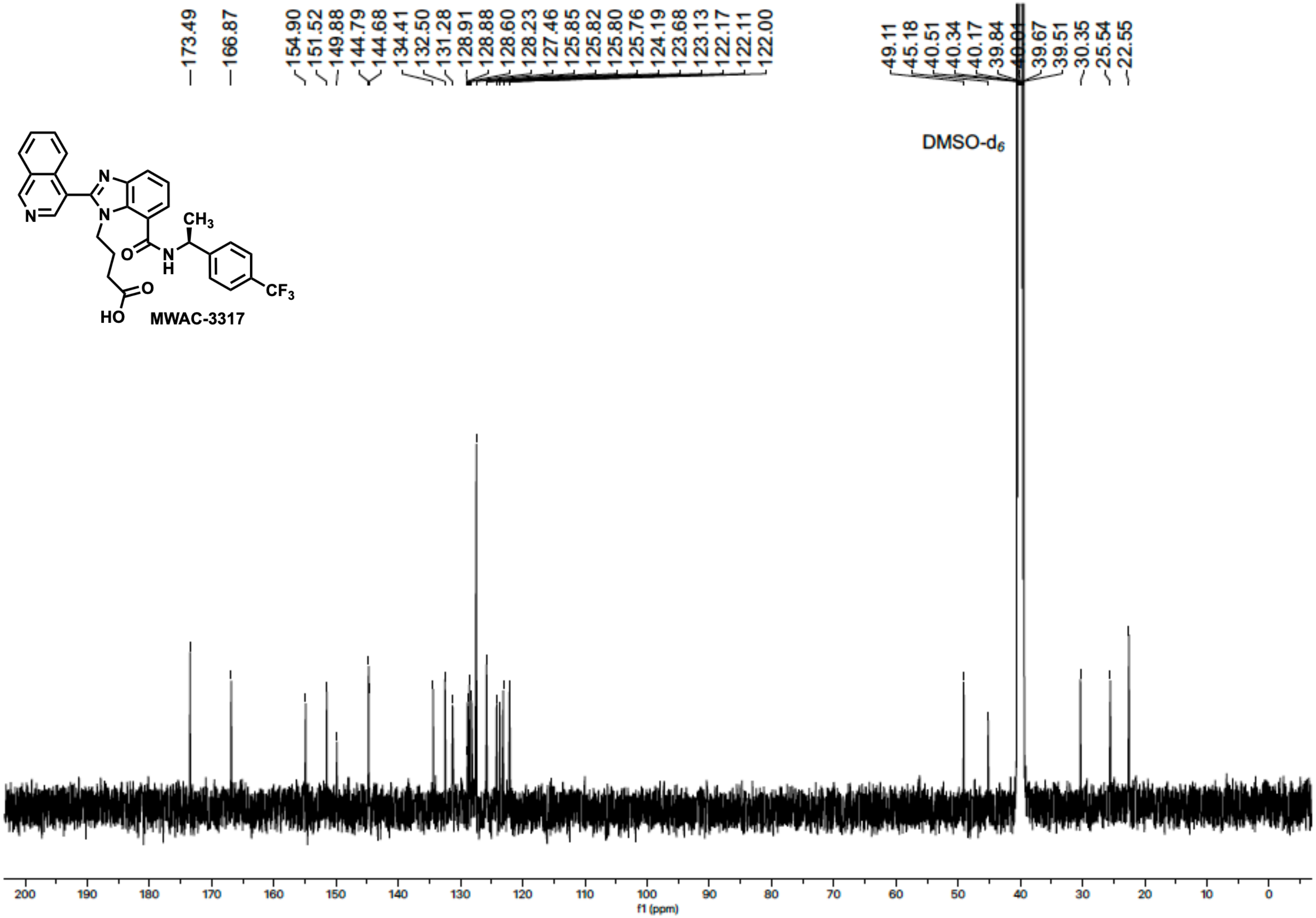

173.49
166.87
154.90
151.52
149.88
144.79
144.68
134.41
132.50
131.28
128.91
128.88
128.60
128.23
127.46
125.85
125.82
125.80
125.76
124.19
123.68
123.13
122.17
122.11
122.00
49.11
45.18
40.51
40.34
40.17
39.84
40.01
39.67
39.51
30.35
25.54
22.55
DMSO-$d_6$
N
N
N
$CH_3$
O
N
H
$CF_3$
O
HO
MWAC-3317
200 190 180 170 160 150 140 130 120 110 100 90 80 70 60 50 40 30 20 10 0
f1 (ppm)

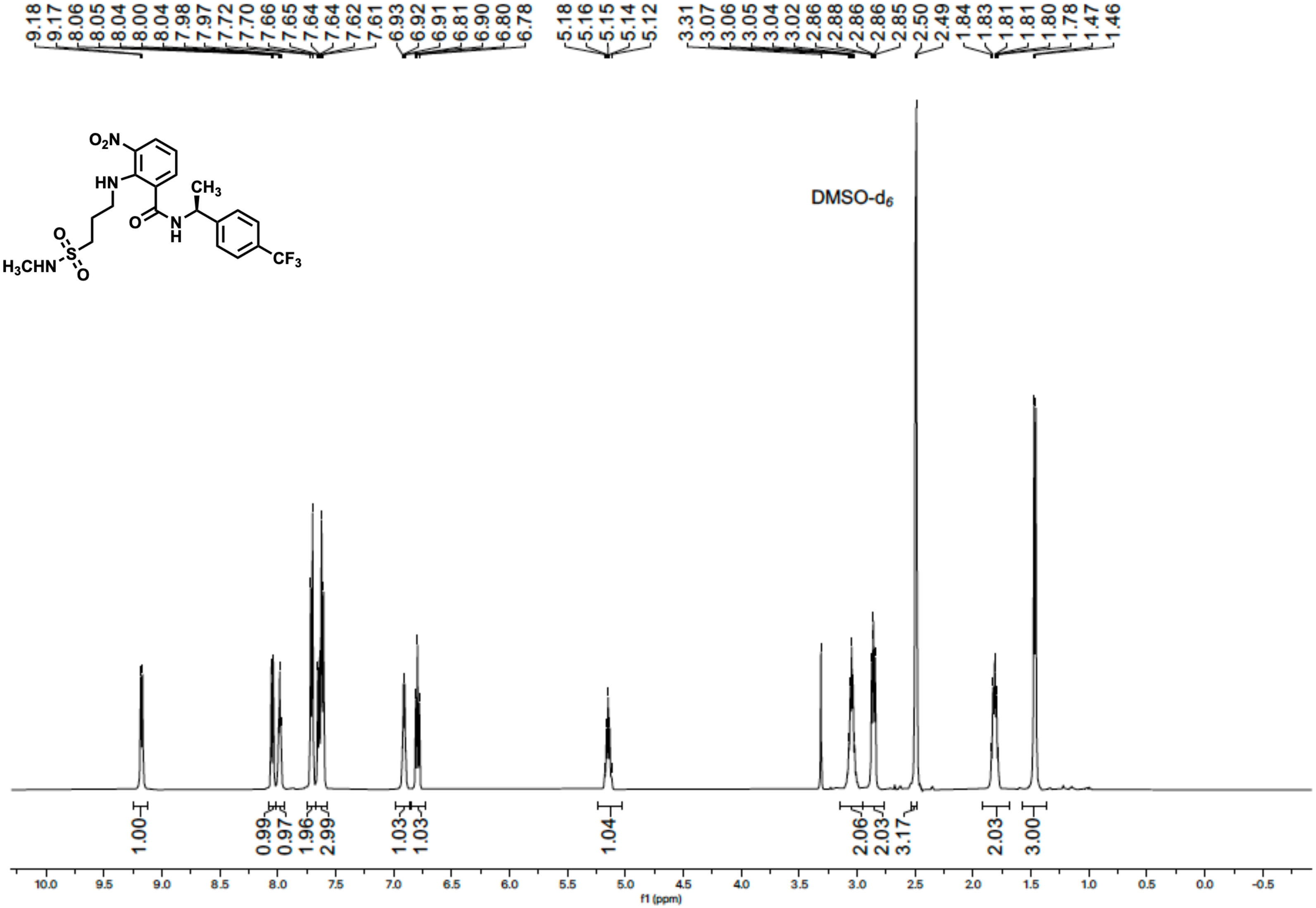

9.18 9.17 8.06 8.05 8.04 8.00 8.04 7.98 7.97 7.72 7.70 7.66 7.65 7.64 7.64 7.62 7.61 6.93 6.92 6.91 6.81 6.90 6.80 6.78
5.18 5.16 5.15 5.14 5.12
3.31 3.07 3.06 3.05 3.04 3.02 2.86 2.88 2.86 2.86 2.85 2.50 2.49 1.84 1.83 1.81 1.81 1.80 1.78 1.47 1.46
$O_2N$
HN
$CH_3$
O
N
H
$CF_3$
O
S
O
$H_3CHN$
DMSO-$d_6$
1.00 0.99 0.97 1.96 2.99 1.03 1.03 1.04 2.06 2.03 3.17 2.03 3.00
10.0 9.5 9.0 8.5 8.0 7.5 7.0 6.5 6.0 5.5 5.0 4.5 4.0 3.5 3.0 2.5 2.0 1.5 1.0 0.5 0.0 -0.5
f1 (ppm)

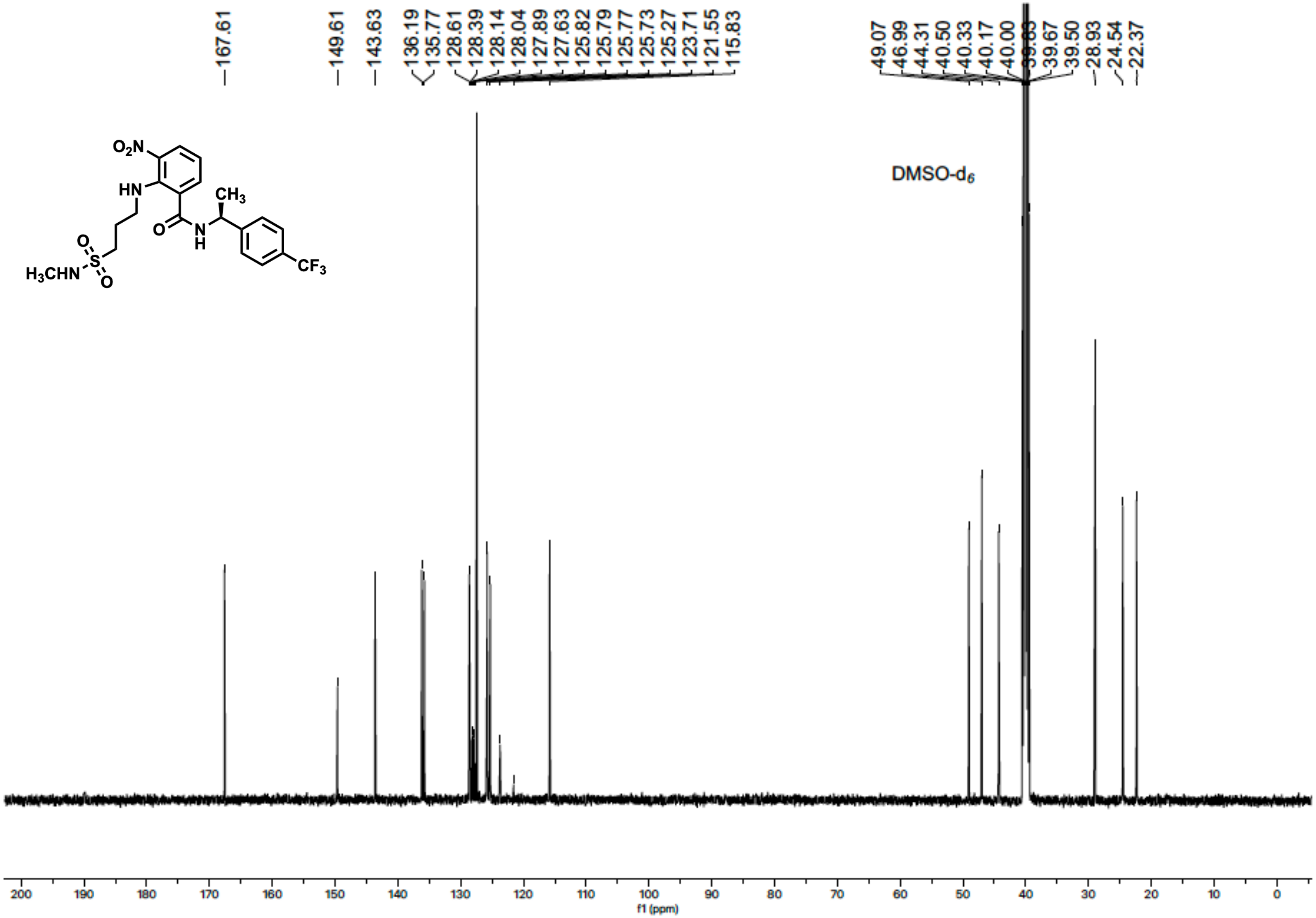

167.61
149.61
143.63
136.19
135.77
128.61
128.39
128.14
128.04
127.89
127.63
125.82
125.79
125.77
125.73
125.27
123.71
121.55
115.83
49.07
46.99
44.31
40.50
40.33
40.17
40.00
39.83
39.67
39.50
28.93
24.54
22.37
$O_2N$
HN
$CH_3$
O
N
H
$CF_3$
O
S
O
$H_3CHN$
DMSO-$d_6$
200 190 180 170 160 150 140 130 120 110 100 90 80 70 60 50 40 30 20 10 0
f1 (ppm)

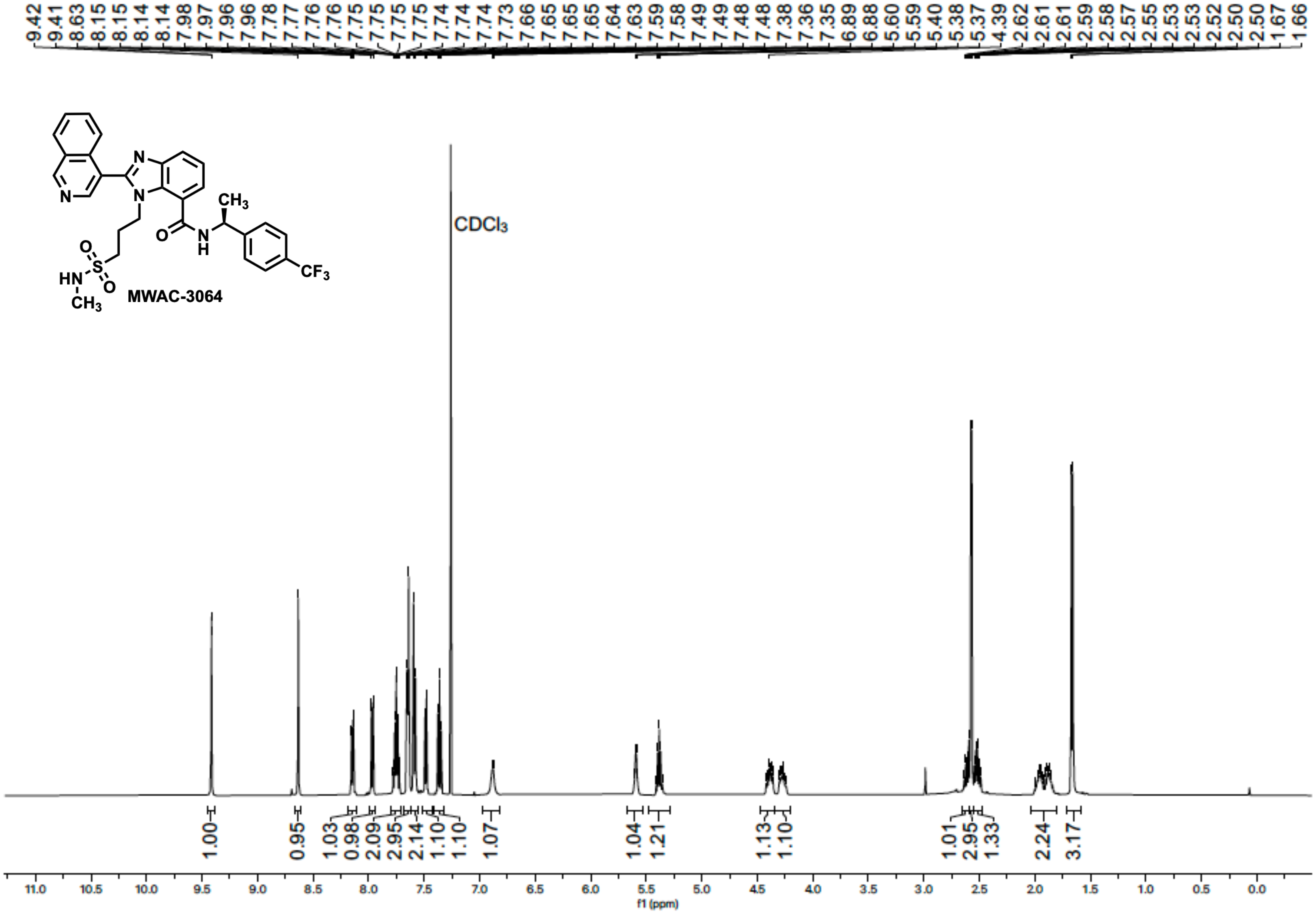

9.42 9.41 8.63 8.15 8.15 8.14 8.14 7.98 7.97 7.96 7.96 7.78 7.77 7.76 7.76 7.75 7.75 7.75 7.75 7.74 7.74 7.74 7.73 7.66 7.65 7.65 7.65 7.64 7.63 7.59 7.58 7.49 7.49 7.48 7.48 7.38 7.36 7.35 6.89 6.88 5.60 5.59 5.40 5.38 5.37 4.39 2.62 2.61 2.61 2.59 2.58 2.57 2.55 2.53 2.53 2.52 2.50 2.50 1.67 1.66
N
N
N
$CH_3$
O
N
H
$CF_3$
O
S
O
HN
$CH_3$
MWAC-3064
$CDCl_3$
1.00 0.95 1.03 0.98 2.09 2.95 2.14 1.10 1.10 1.07 1.04 1.21 1.13 1.10 1.01 2.95 1.33 2.24 3.17
11.0 10.5 10.0 9.5 9.0 8.5 8.0 7.5 7.0 6.5 6.0 5.5 5.0 4.5 4.0 3.5 3.0 2.5 2.0 1.5 1.0 0.5 0.0
f1 (ppm)

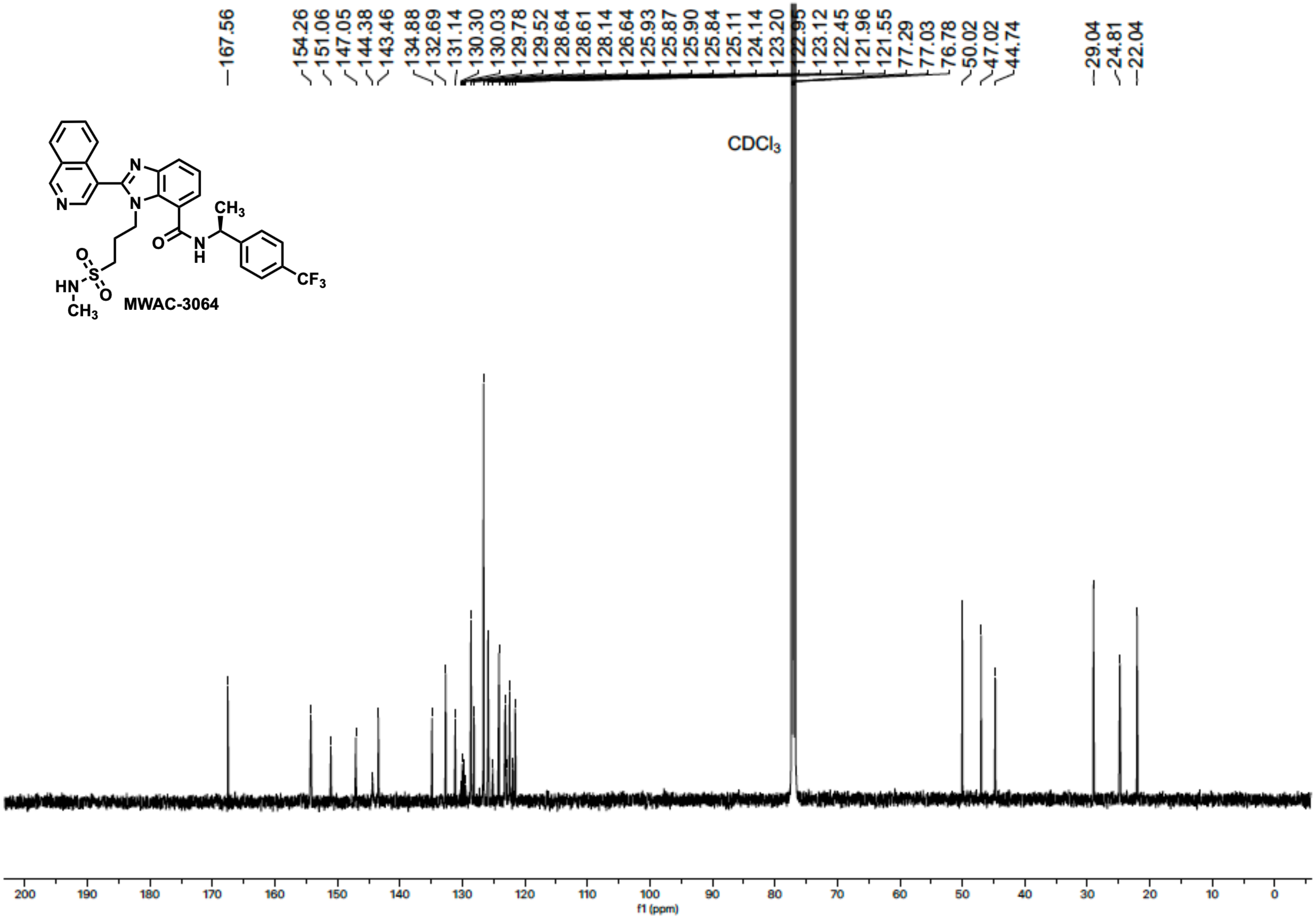

167.56
154.26
151.06
147.05
144.38
143.46
134.88
132.69
131.14
130.30
130.03
129.78
129.52
128.64
128.61
128.14
126.64
125.93
125.87
125.90
125.84
125.11
124.14
123.20
122.95
123.12
122.45
121.96
121.55
77.29
77.03
76.78
50.02
47.02
44.74
29.04
24.81
22.04
$CDCl_3$
N
N
N
$CH_3$
O
N
H
$CF_3$
O
S
O
HN
$CH_3$
MWAC-3064
200 190 180 170 160 150 140 130 120 110 100 90 80 70 60 50 40 30 20 10 0
f1 (ppm)

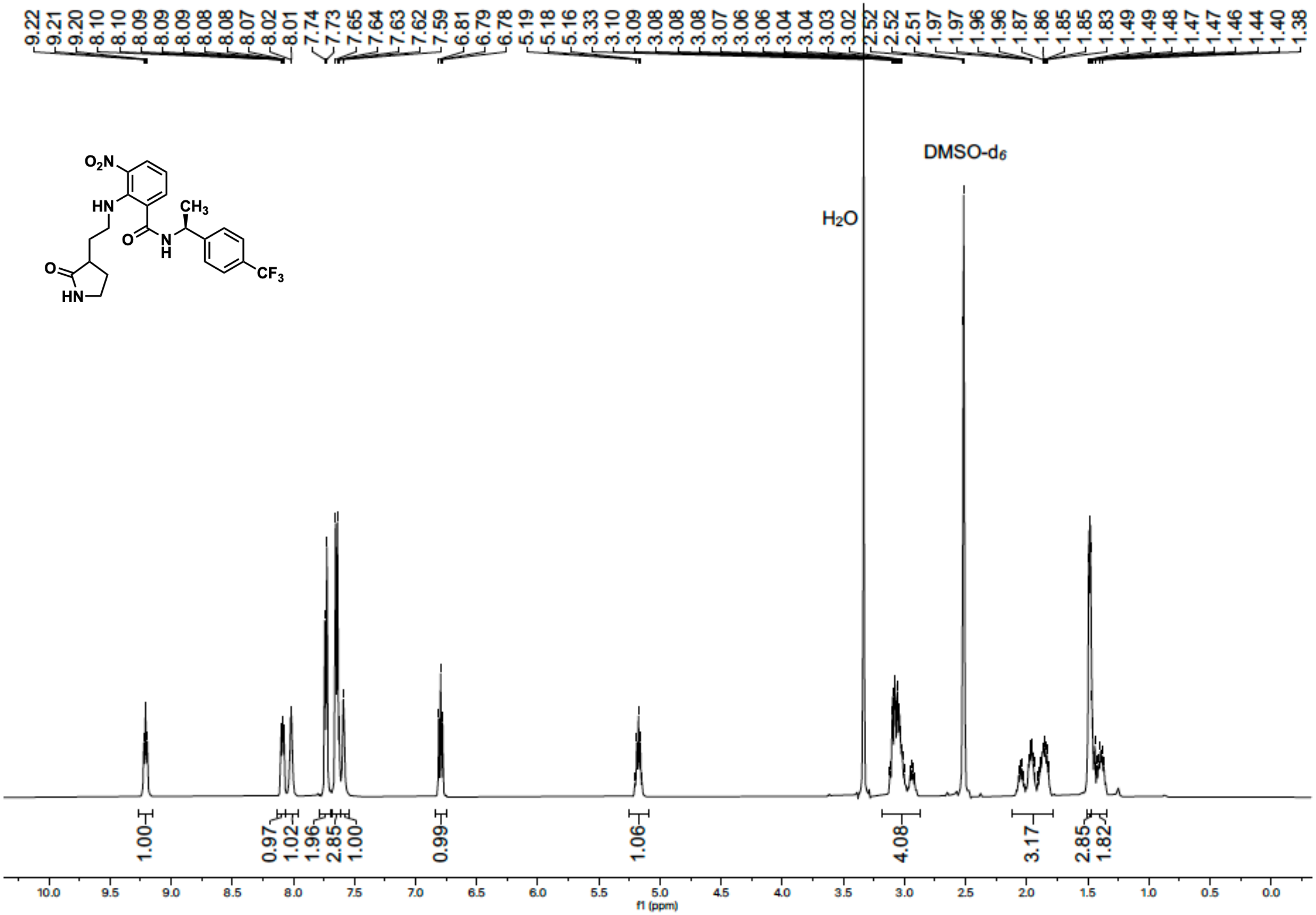

9.22 9.21 9.20 8.10 8.10 8.09 8.09 8.09 8.08 8.08 8.07 8.02 8.01 7.74 7.73 7.65 7.64 7.63 7.62 7.59 6.81 6.79 6.78 5.19 5.18 5.16 3.33 3.10 3.09 3.08 3.08 3.08 3.07 3.06 3.06 3.04 3.04 3.03 3.02 2.52 2.52 2.51 1.97 1.97 1.96 1.96 1.87 1.86 1.85 1.85 1.83 1.49 1.49 1.48 1.47 1.47 1.46 1.44 1.40 1.38
$O_2N$
HN
$CH_3$
O
N
H
$CF_3$
O
HN
DMSO-$d_6$
$H_2O$
1.00 0.97 1.02 1.96 2.85 1.00 0.99 1.06 4.08 3.17 2.85 1.82
10.0 9.5 9.0 8.5 8.0 7.5 7.0 6.5 6.0 5.5 5.0 4.5 4.0 3.5 3.0 2.5 2.0 1.5 1.0 0.5 0.0
f1 (ppm)

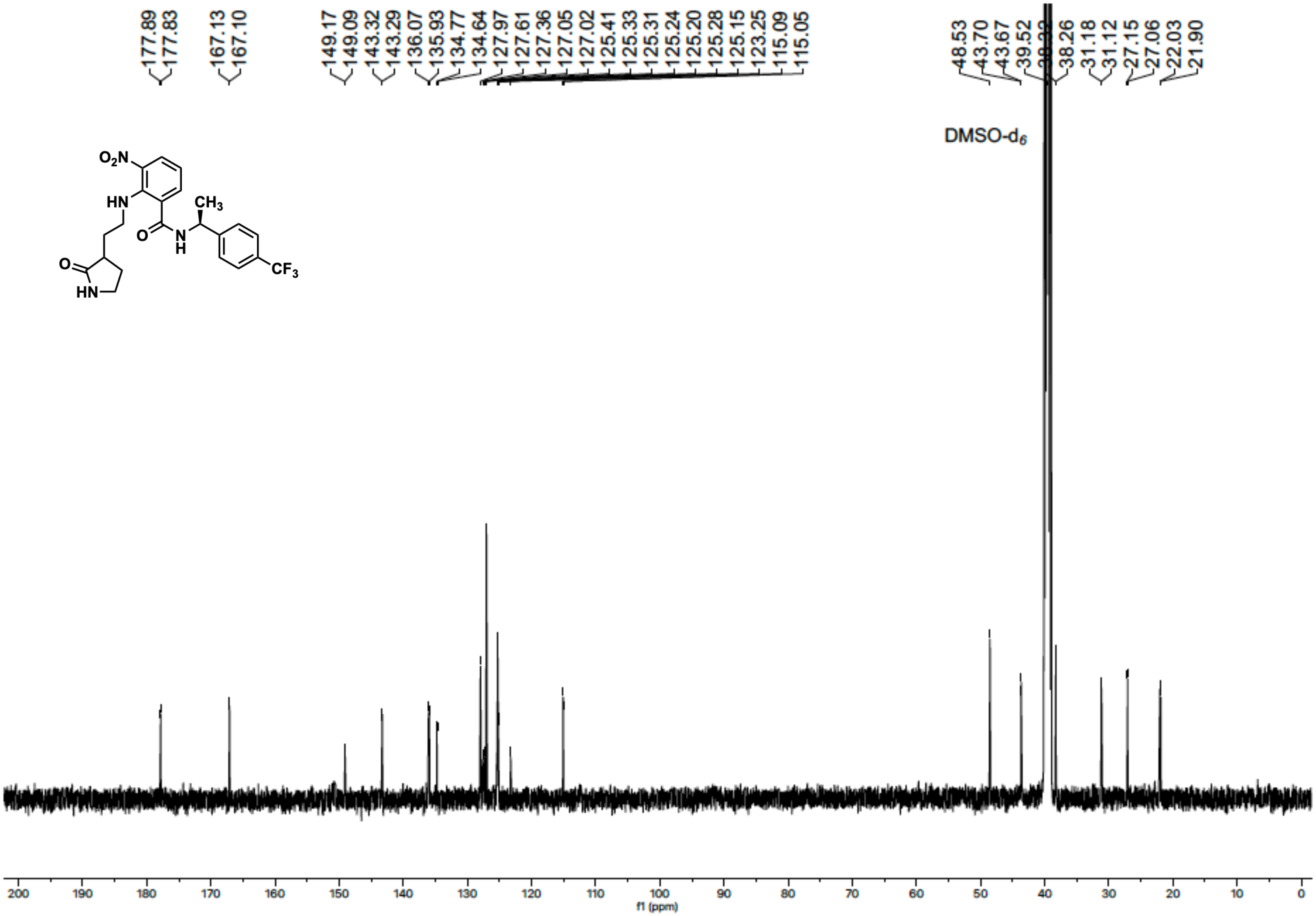

177.89
177.83
167.13
167.10
149.17
149.09
143.32
143.29
136.07
135.93
134.77
134.64
127.97
127.61
127.36
127.05
127.02
125.41
125.33
125.31
125.24
125.20
125.28
125.15
123.25
115.09
115.05
48.53
43.70
43.67
39.52
38.26
31.18
31.12
27.15
27.06
22.03
21.90
DMSO-$d_6$
$O_2N$
HN
$CH_3$
O
N
H
$CF_3$
O
HN
200 190 180 170 160 150 140 130 120 110 100 90 80 70 60 50 40 30 20 10 0
f1 (ppm)

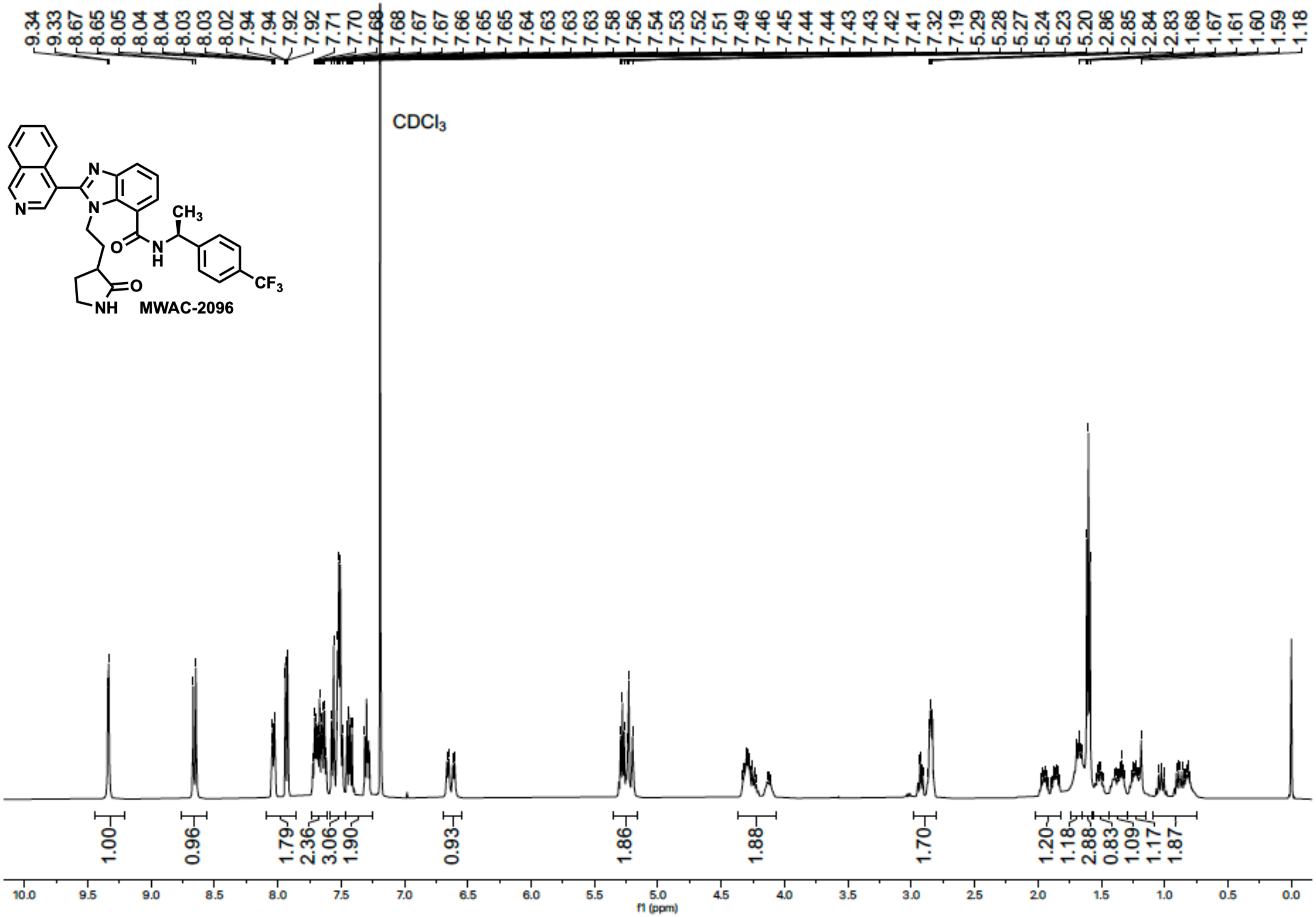

9.34 9.33 8.67 8.65 8.05 8.04 8.04 8.03 8.03 8.02 7.94 7.94 7.92 7.92 7.71 7.70 7.68 7.68 7.67 7.67 7.66 7.65 7.65 7.64 7.63 7.63 7.63 7.58 7.56 7.54 7.53 7.52 7.51 7.49 7.46 7.45 7.44 7.44 7.43 7.43 7.42 7.41 7.32 7.19 5.29 5.28 5.27 5.24 5.23 5.20 2.86 2.85 2.84 2.83 1.68 1.67 1.61 1.60 1.59 1.18
$CDCl_3$
N
N
N
$CH_3$
O
N
H
$CF_3$
O
NH
MWAC-2096
1.00 0.96 1.79 2.36 3.06 1.90 0.93 1.86 1.88 1.70 1.20 1.18 2.88 0.83 1.09 1.17 1.87
10.0 9.5 9.0 8.5 8.0 7.5 7.0 6.5 6.0 5.5 5.0 4.5 4.0 3.5 3.0 2.5 2.0 1.5 1.0 0.5 0.0
f1 (ppm)

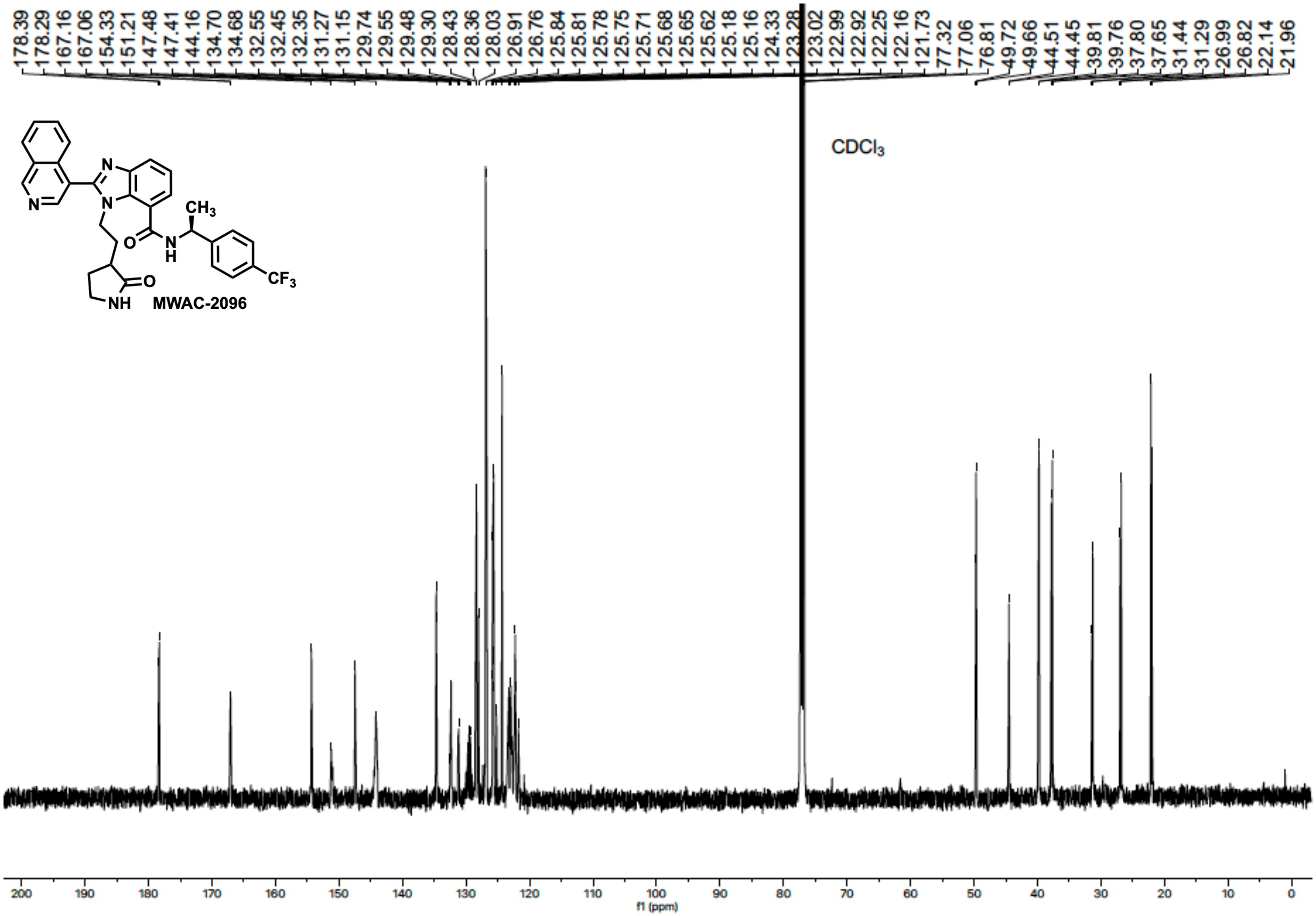

178.39
178.29
167.16
167.06
154.33
151.21
147.48
147.41
144.16
134.70
134.68
132.55
132.45
132.35
131.27
131.15
129.74
129.55
129.48
129.30
128.43
128.36
128.03
126.91
126.76
125.84
125.81
125.78
125.75
125.71
125.68
125.65
125.62
125.18
125.16
124.33
123.28
123.02
122.99
122.92
122.25
122.16
121.73
77.32
77.06
76.81
49.72
49.66
44.51
44.45
39.81
39.76
37.80
37.65
31.44
31.29
26.99
26.82
22.14
21.96
$CDCl_3$
N
N
N
$CH_3$
O
N
H
$CF_3$
O
NH
MWAC-2096
200 190 180 170 160 150 140 130 120 110 100 90 80 70 60 50 40 30 20 10 0
f1 (ppm)

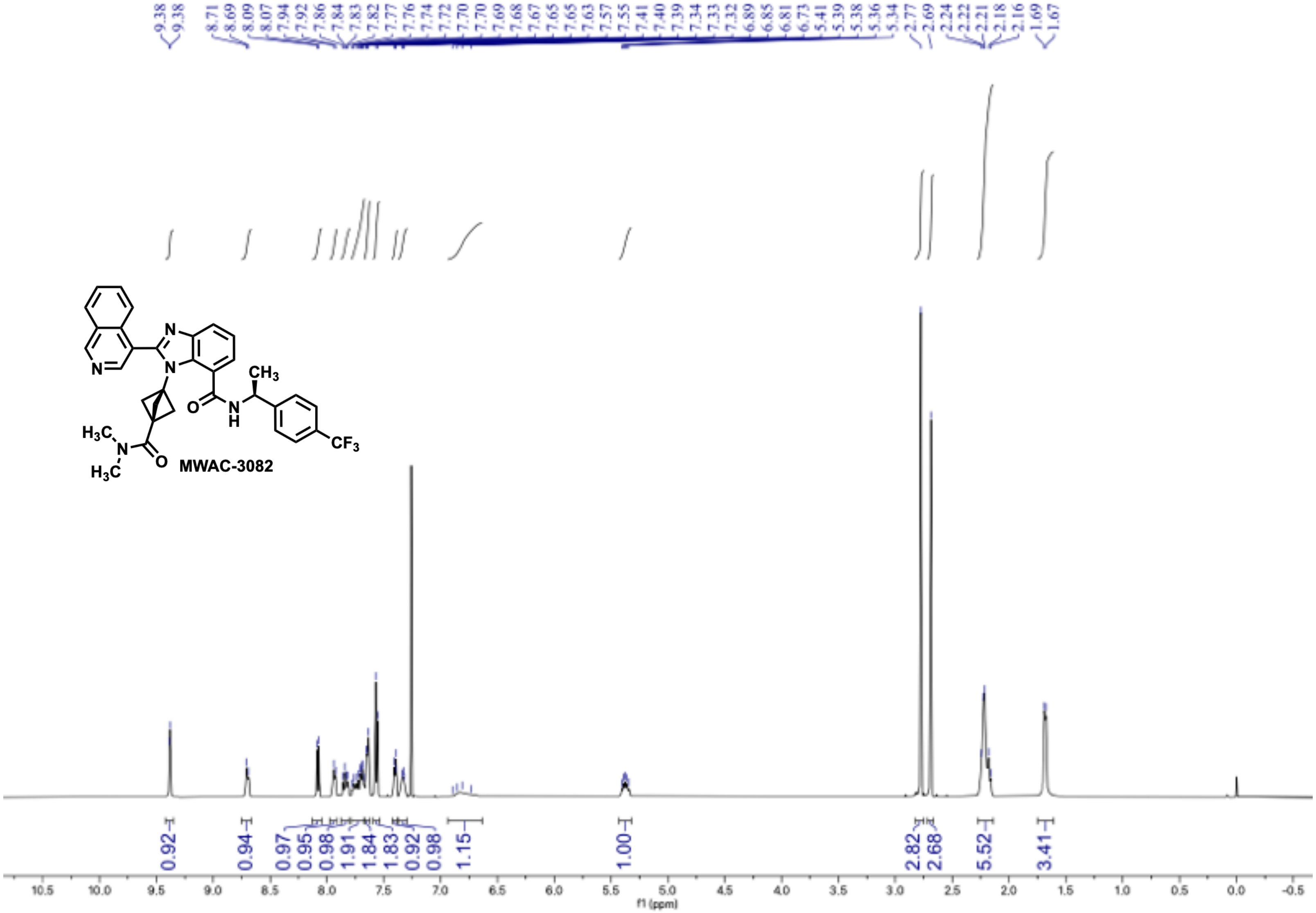

9.38 9.38 8.71 8.69 8.09 8.07 7.94 7.92 7.86 7.84 7.83 7.82 7.77 7.76 7.74 7.72 7.70 7.70 7.69 7.68 7.67 7.65 7.65 7.63 7.57 7.55 7.41 7.40 7.39 7.34 7.33 7.32 6.89 6.85 6.81 6.73 5.41 5.39 5.38 5.36 5.34 2.77 2.69 2.24 2.22 2.21 2.18 2.16 1.69 1.67
N
N
N
$CH_3$
O
N
H
$CF_3$
$H_3C$
N
$H_3C$
O
MWAC-3082
0.92 0.94 0.97 0.95 0.98 1.91 1.84 1.83 0.92 0.98 1.15 1.00 2.82 2.68 5.52 3.41
10.5 10.0 9.5 9.0 8.5 8.0 7.5 7.0 6.5 6.0 5.5 5.0 4.5 4.0 3.5 3.0 2.5 2.0 1.5 1.0 0.5 0.0 -0.5
f1 (ppm)

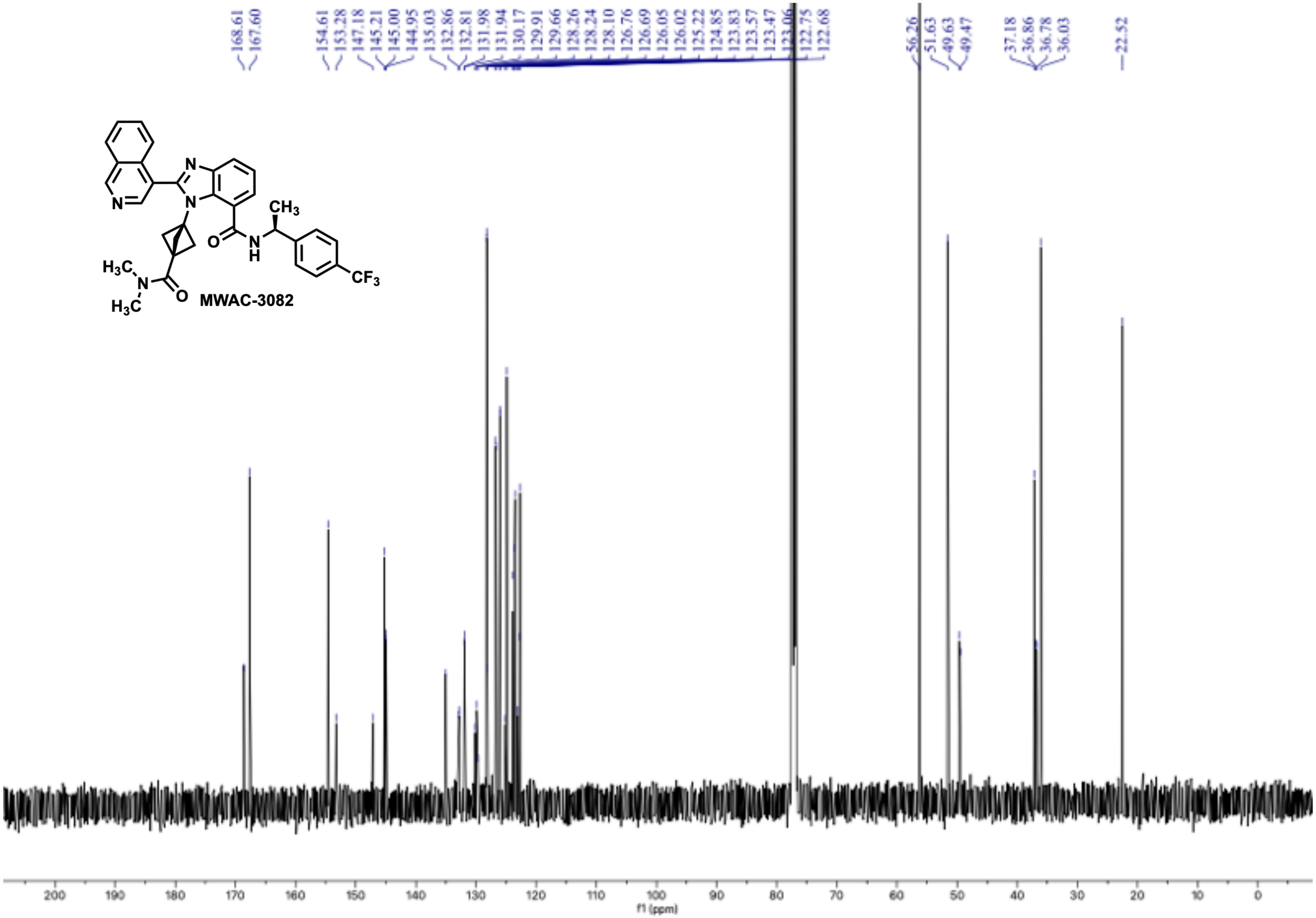

168.61
167.60
154.61
153.28
147.18
145.21
145.00
144.95
135.03
132.86
132.81
131.98
131.94
130.17
129.91
129.66
128.26
128.24
128.10
126.76
126.69
126.05
126.02
125.22
124.85
123.83
123.57
123.47
123.06
122.75
122.68
56.26
51.63
49.63
49.47
37.18
36.86
36.78
36.03
22.52
N
N
N
$CH_3$
O
N
H
$CF_3$
$H_3C$
N
$H_3C$
O
MWAC-3082
200 190 180 170 160 150 140 130 120 110 100 90 80 70 60 50 40 30 20 10 0
f1 (ppm)

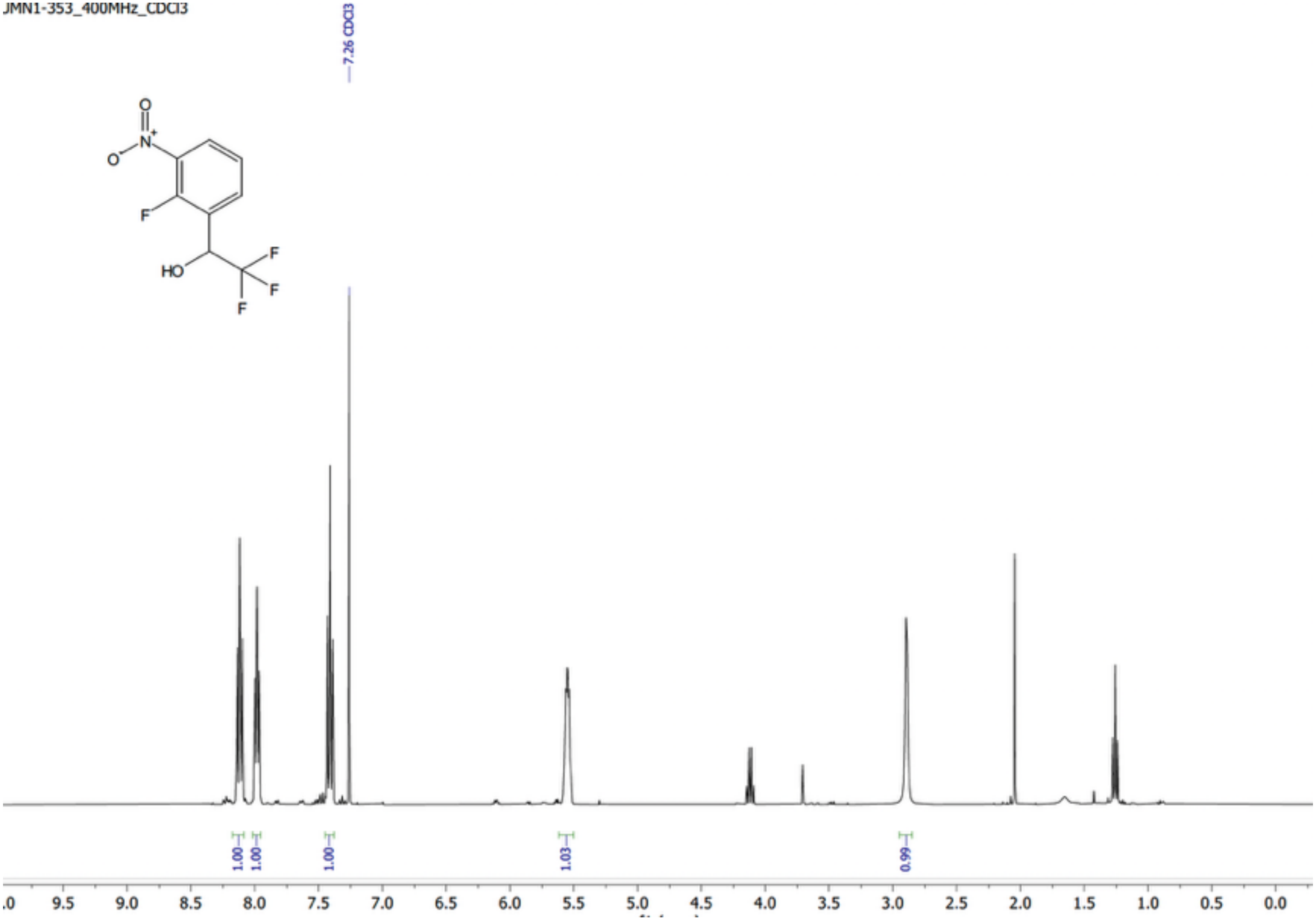

JMN1-353_400MHz_CDCl3
7.26 CDCl3
O
N+
O-
F
HO
F
F
F
1.00
1.00
1.00
1.03
0.99
.0 9.5 9.0 8.5 8.0 7.5 7.0 6.5 6.0 5.5 5.0 4.5 4.0 3.5 3.0 2.5 2.0 1.5 1.0 0.5 0.0

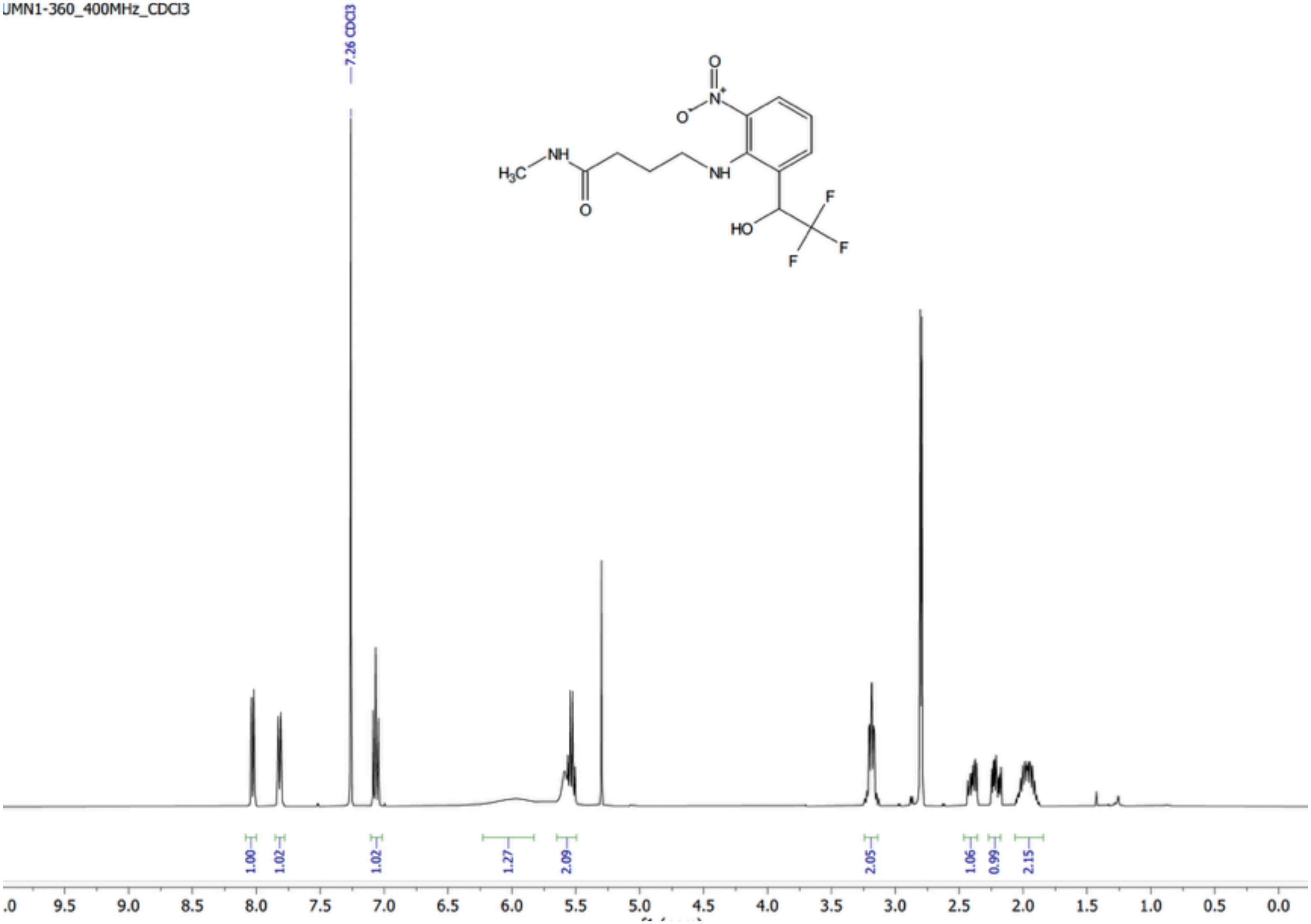

UMN1-360_400MHz_CDCl3
7.26 CDCl3
O
N+
O-
NH
H3C
O
NH
HO
F
F
F
1.00
1.02
1.02
1.27
2.09
2.05
1.06
0.99
2.15
.0 9.5 9.0 8.5 8.0 7.5 7.0 6.5 6.0 5.5 5.0 4.5 4.0 3.5 3.0 2.5 2.0 1.5 1.0 0.5 0.0

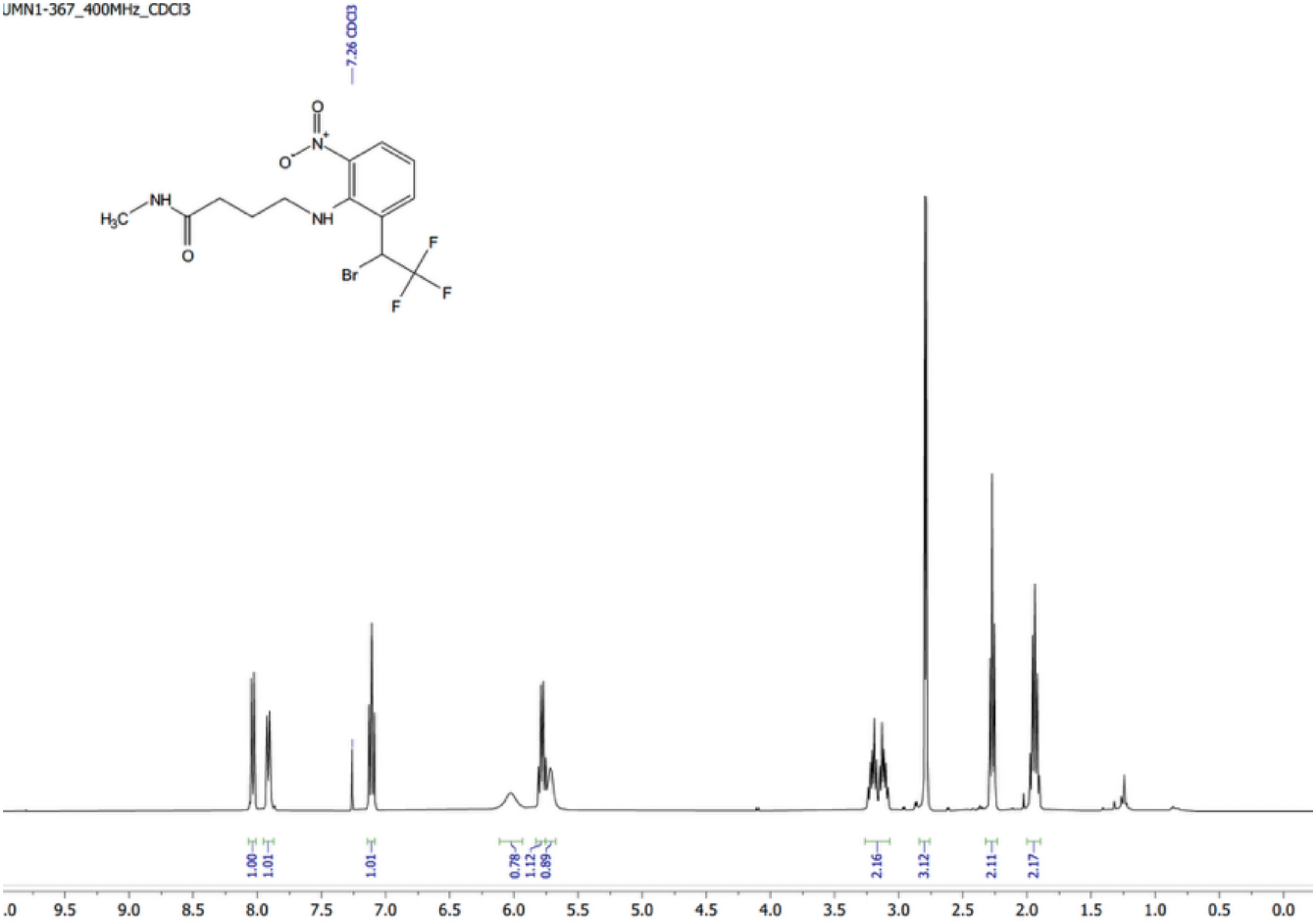

UMN1-367_400MHz_CDCl3
7.26 CDCl3
O
N+
O-
NH
H3C
O
NH
Br
F
F
F
1.00
1.01
1.01
0.78
1.12
0.89
2.16
3.12
2.11
2.17
.0 9.5 9.0 8.5 8.0 7.5 7.0 6.5 6.0 5.5 5.0 4.5 4.0 3.5 3.0 2.5 2.0 1.5 1.0 0.5 0.0

DDA-UMN1-430-dia1.1.fid
DDA-UMN1-430-dia1
PROTON CDCl3 D:\\ umn 10

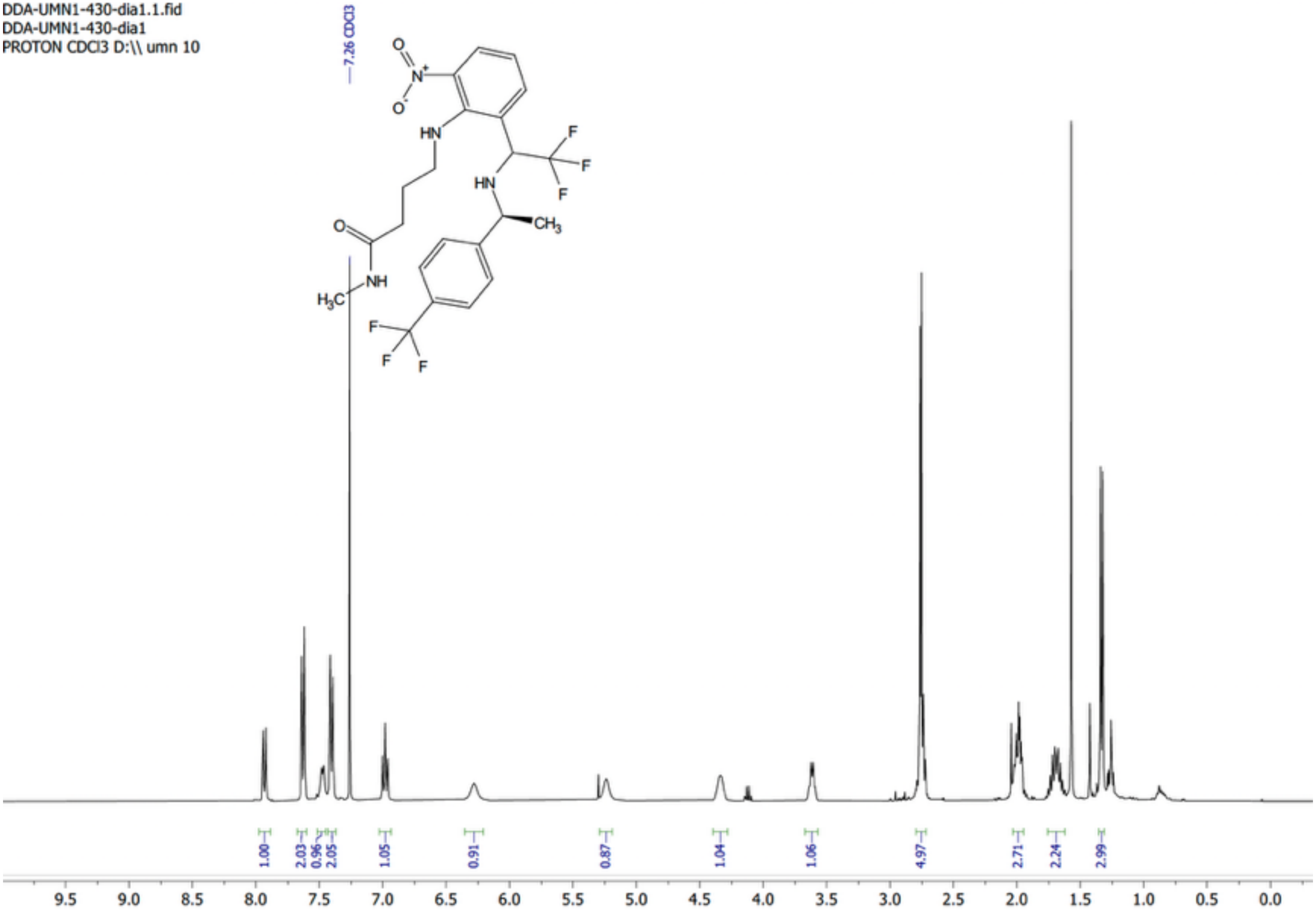

DDA-UMN1-430-dia2.1.fid
DDA-UMN1-430-F2
PROTON CDCl3 D:\\ umn 41

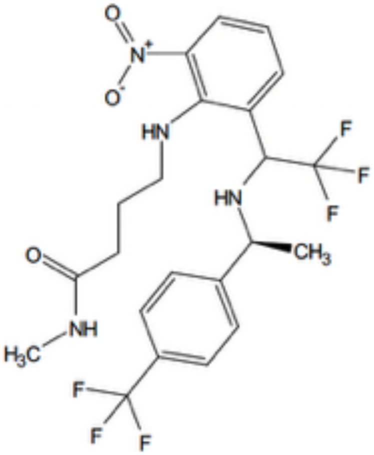


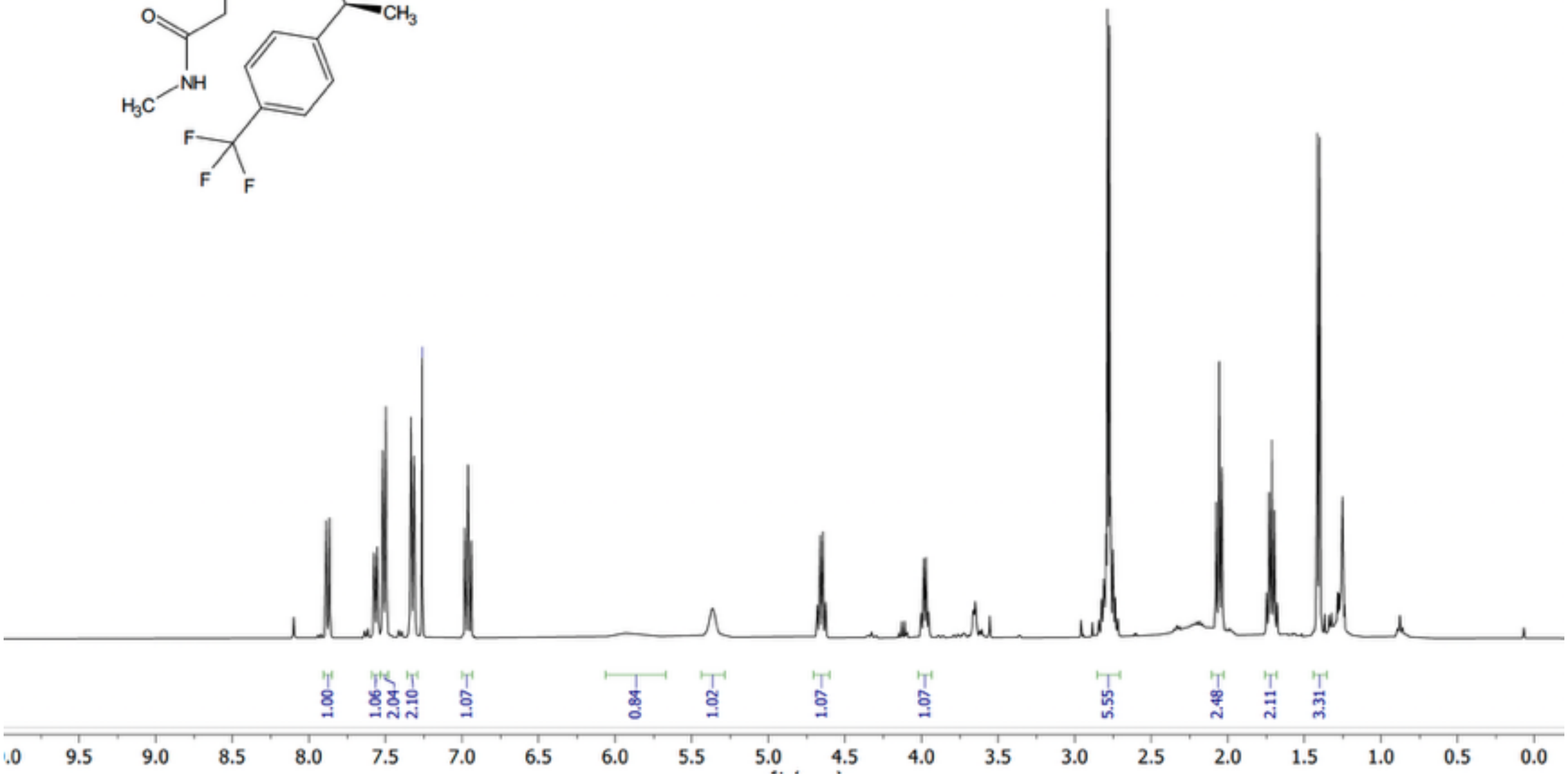

SPC-UMN-104-dia1_400MHz_DMSO

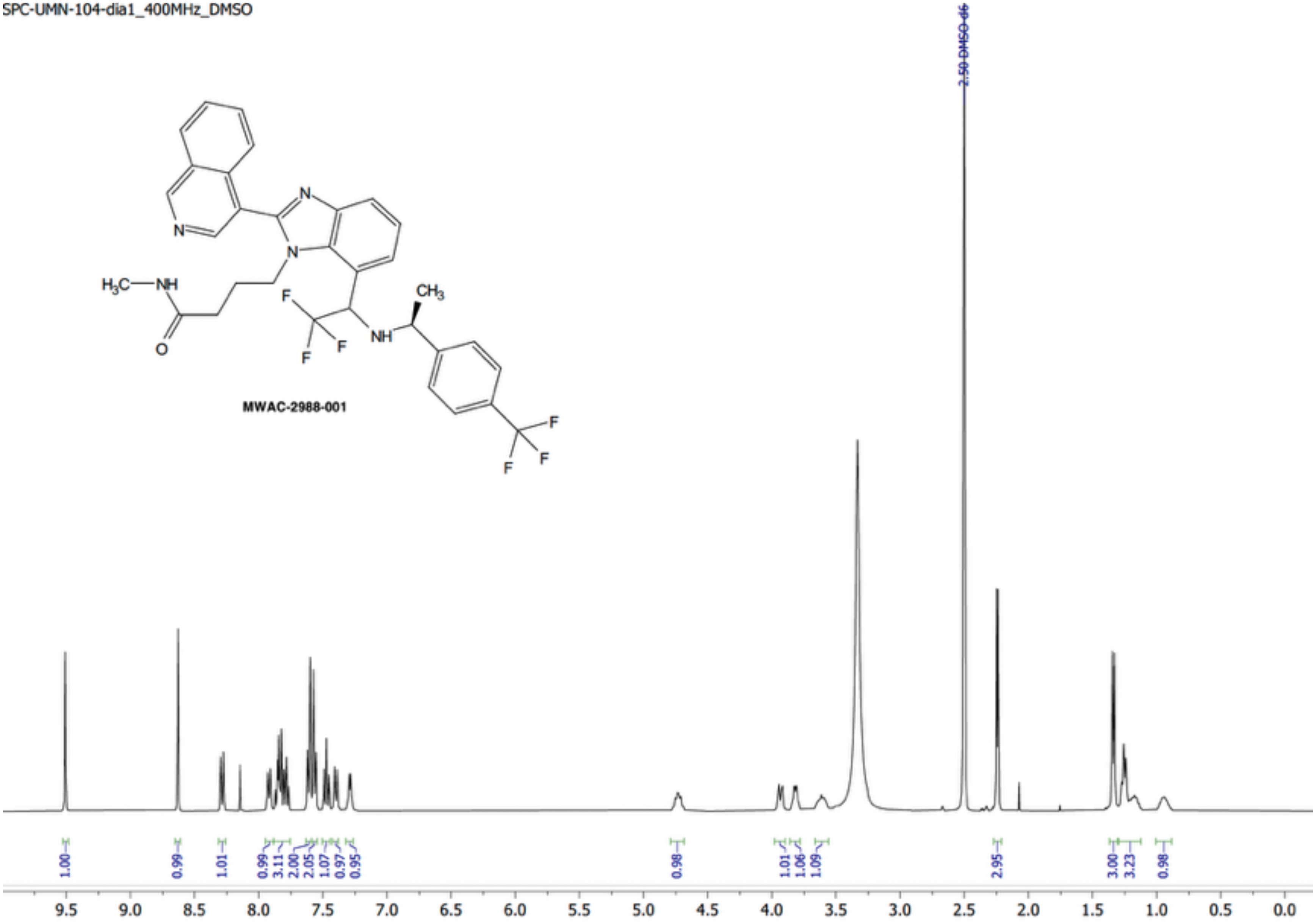

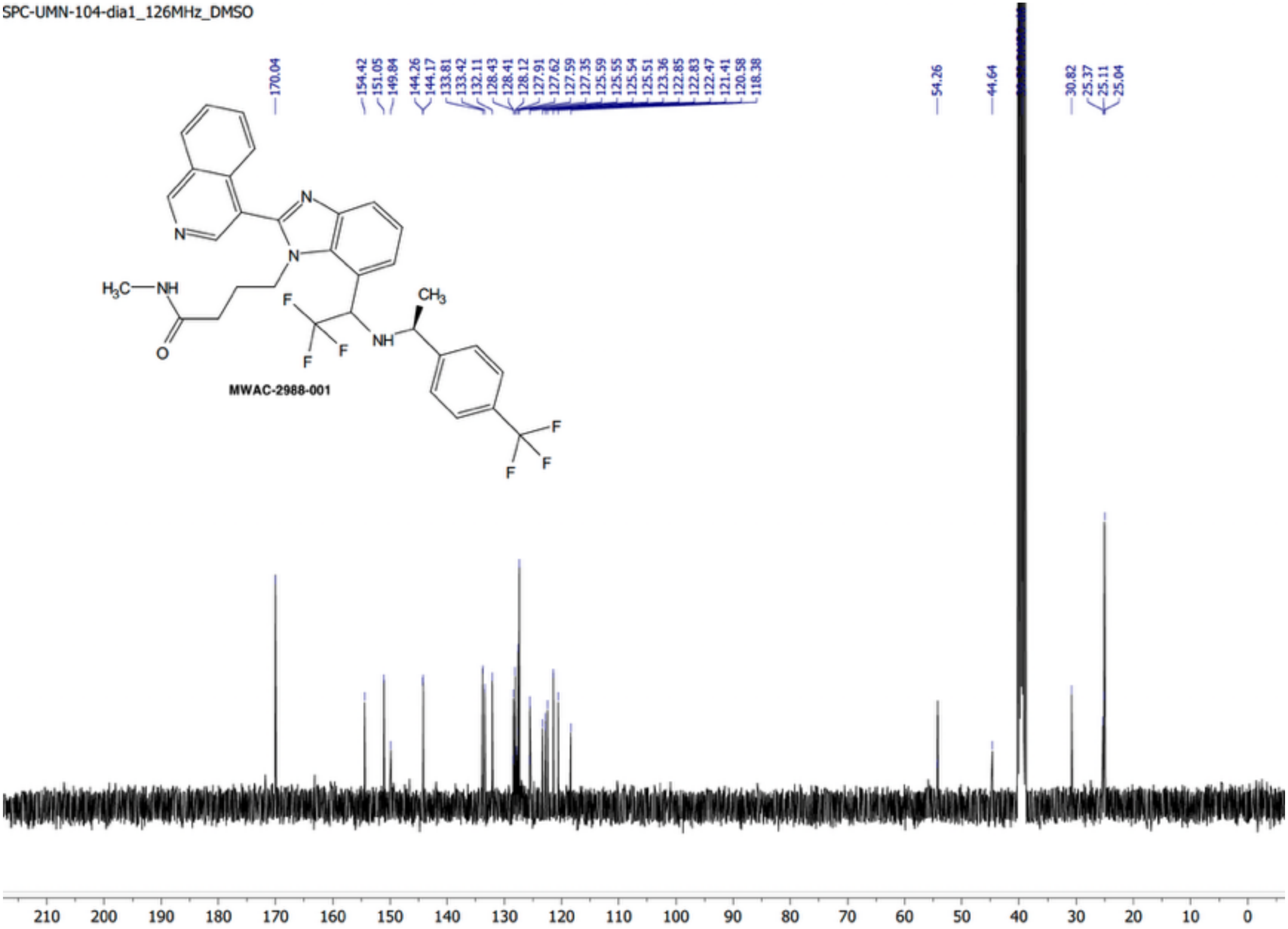

SPC-UMN-104-dia1_126MHz_DMSO
170.04
154.42
151.05
149.84
144.26
144.17
133.81
133.42
132.11
128.43
128.41
128.12
127.91
127.62
127.59
127.35
125.59
125.55
125.54
125.51
123.36
122.85
122.83
122.47
121.41
120.58
118.38
54.26
44.64
39.52 DMSO-d6
30.82
25.37
25.11
25.04
N
N
N
$H_3C$
NH
O
F
F
F
NH
$CH_3$
F
F
F
MWAC-2988-001
210 200 190 180 170 160 150 140 130 120 110 100 90 80 70 60 50 40 30 20 10 0

SPC-UMN-104-dia2_400MHz_DMSO

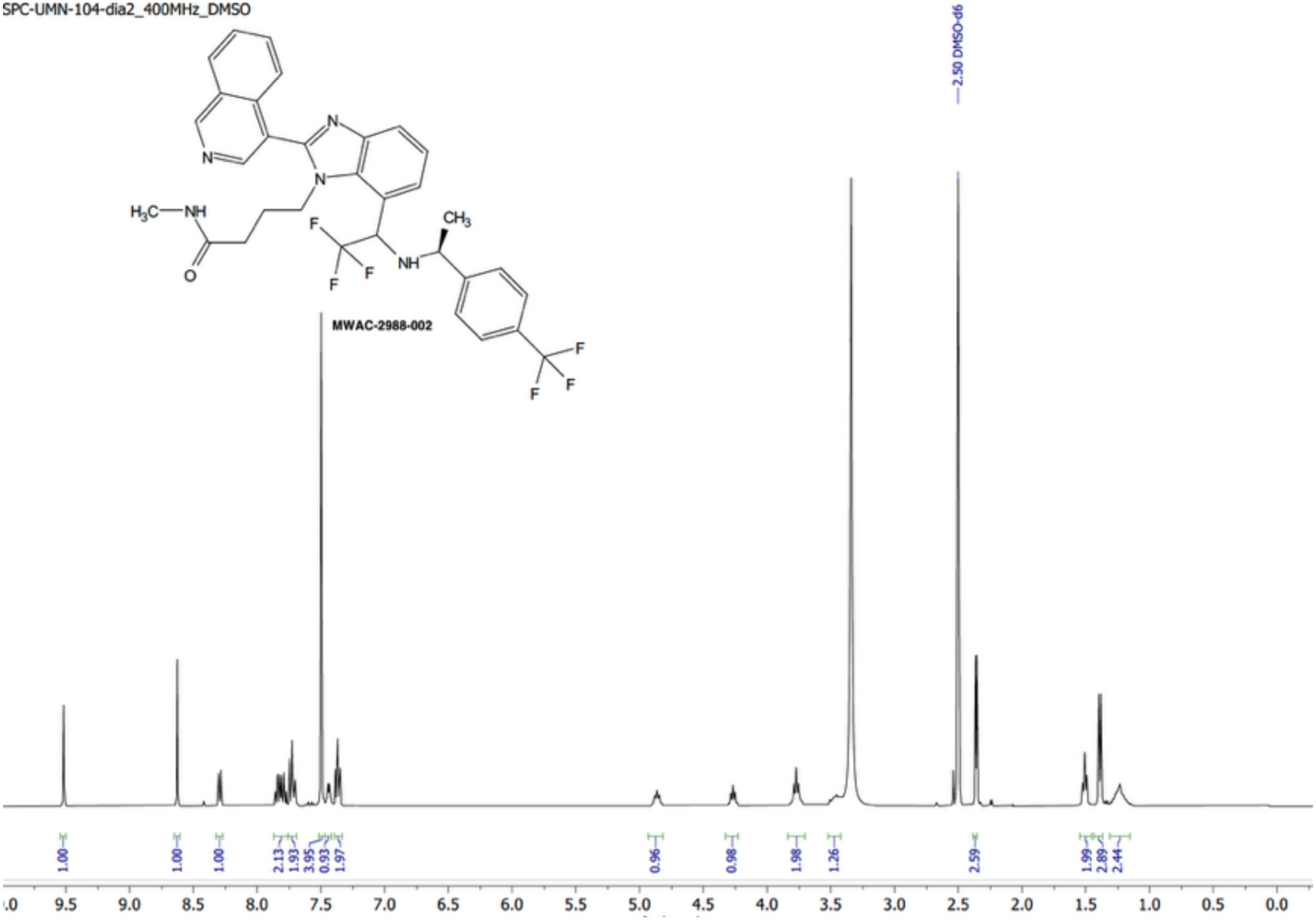

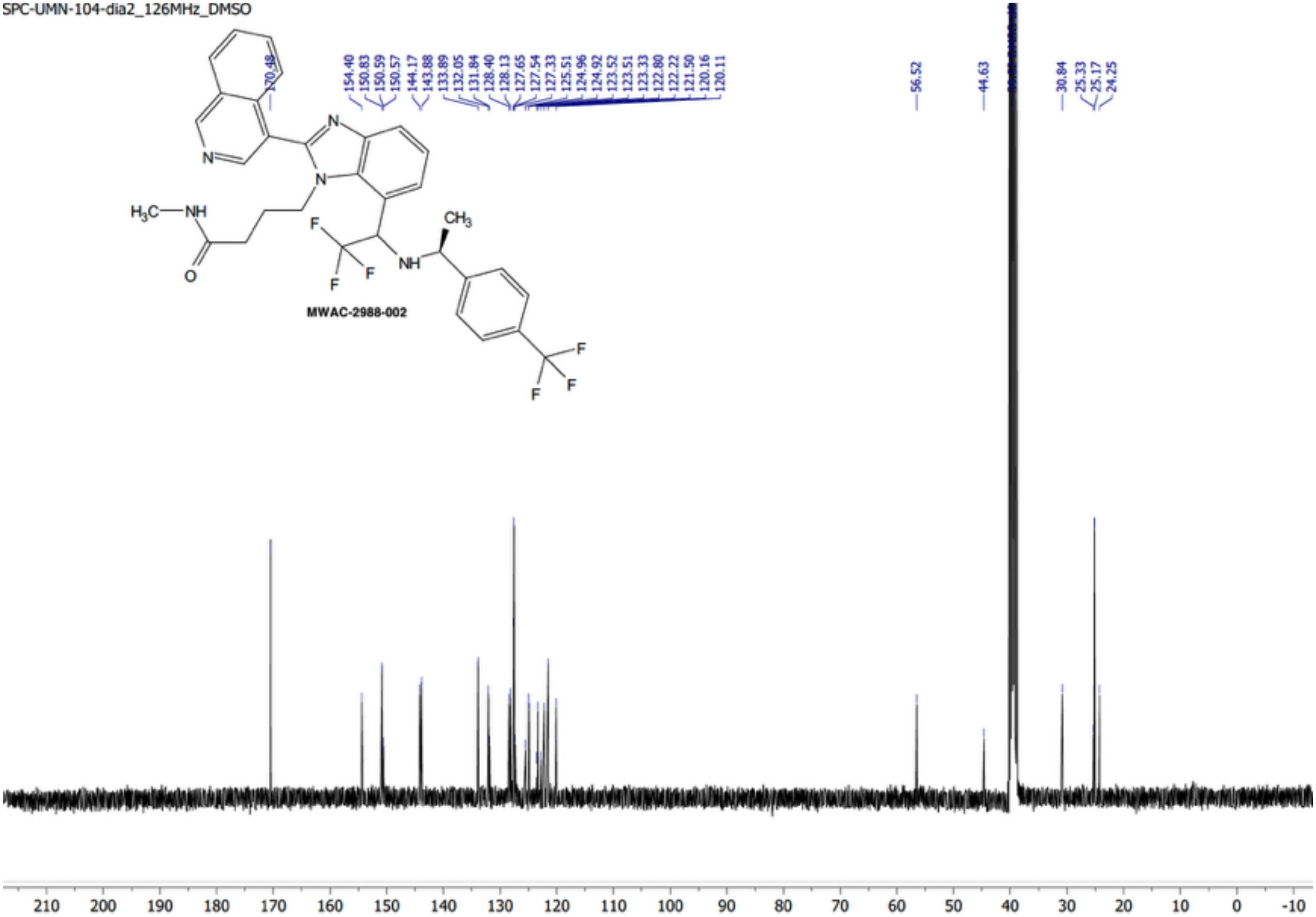

SPC-UMN-104-dia2_126MHz_DMSO
170.48
154.40
150.83
150.59
150.57
144.17
143.88
133.89
132.05
131.84
128.40
128.13
127.65
127.54
127.33
125.51
124.96
124.92
123.52
123.51
123.33
122.80
122.22
121.50
120.16
120.11
56.52
44.63
30.84
25.33
25.17
24.25
N
N
N
$H_3C$
NH
O
F
F
F
$CH_3$
NH
F
F
F
MWAC-2988-002
210 200 190 180 170 160 150 140 130 120 110 100 90 80 70 60 50 40 30 20 10 0 -10

UMN1-369-dia-1_400MHz_CDCl3

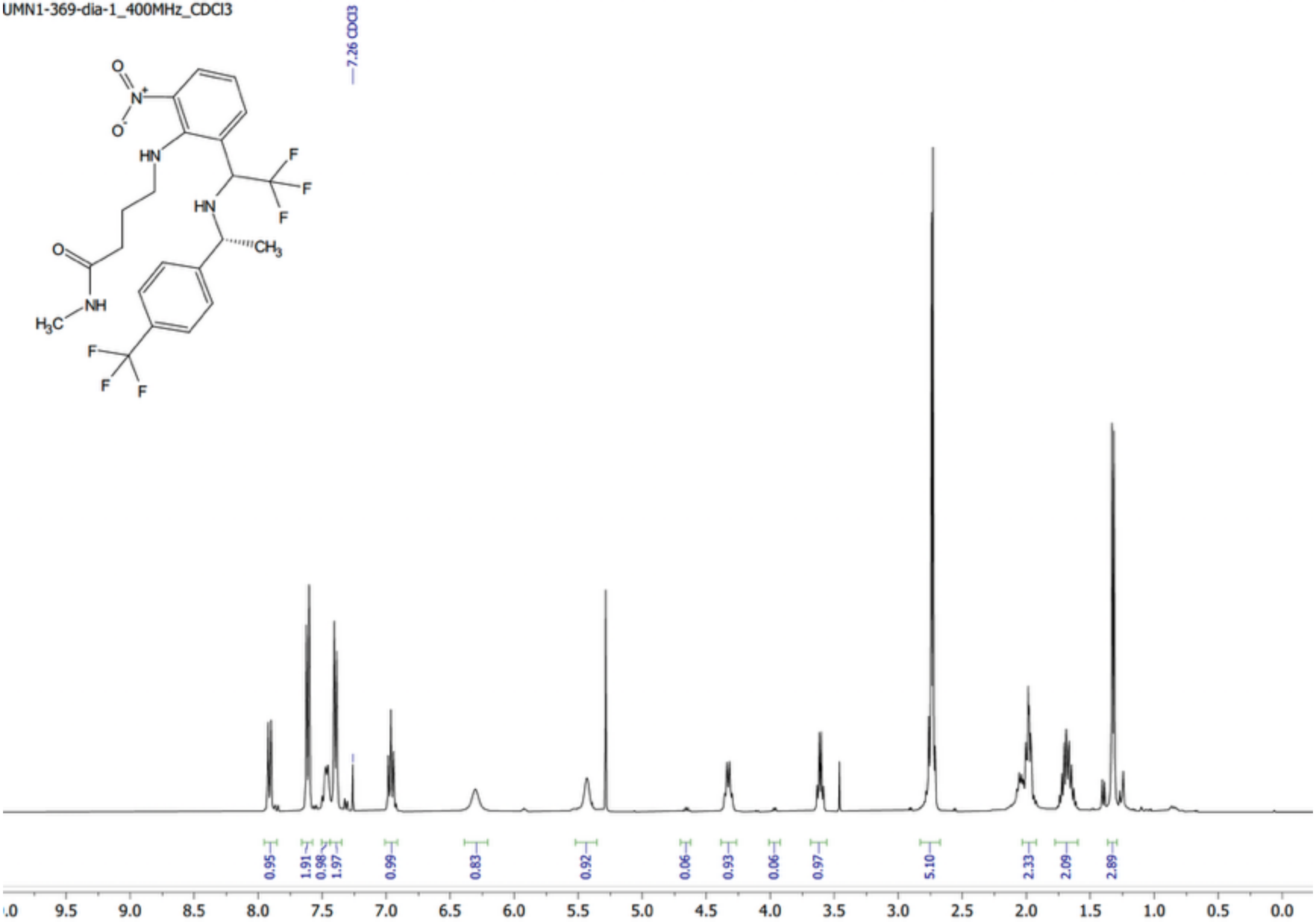

SPC-UMN-148-dia1_400MHz_DMSO

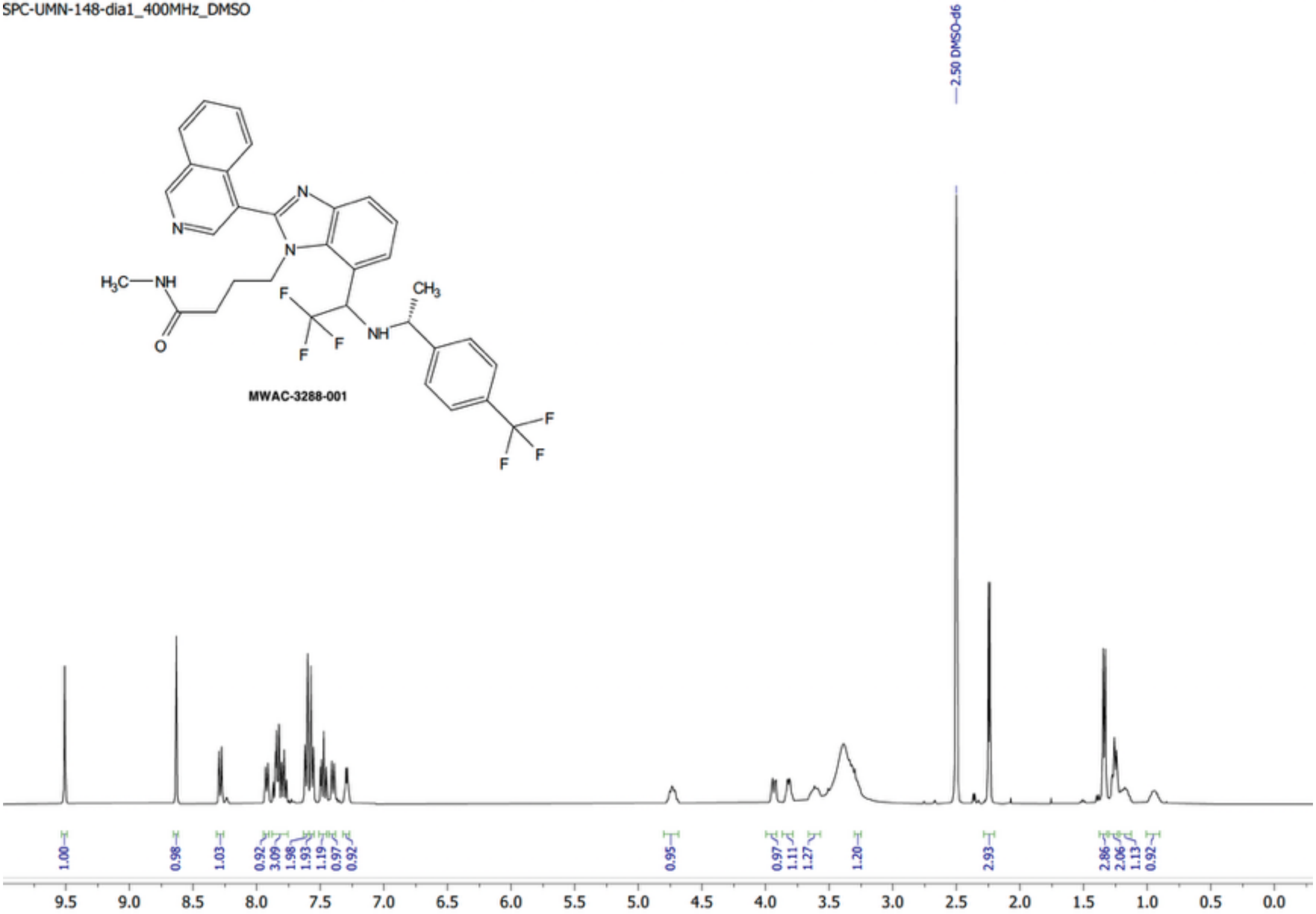

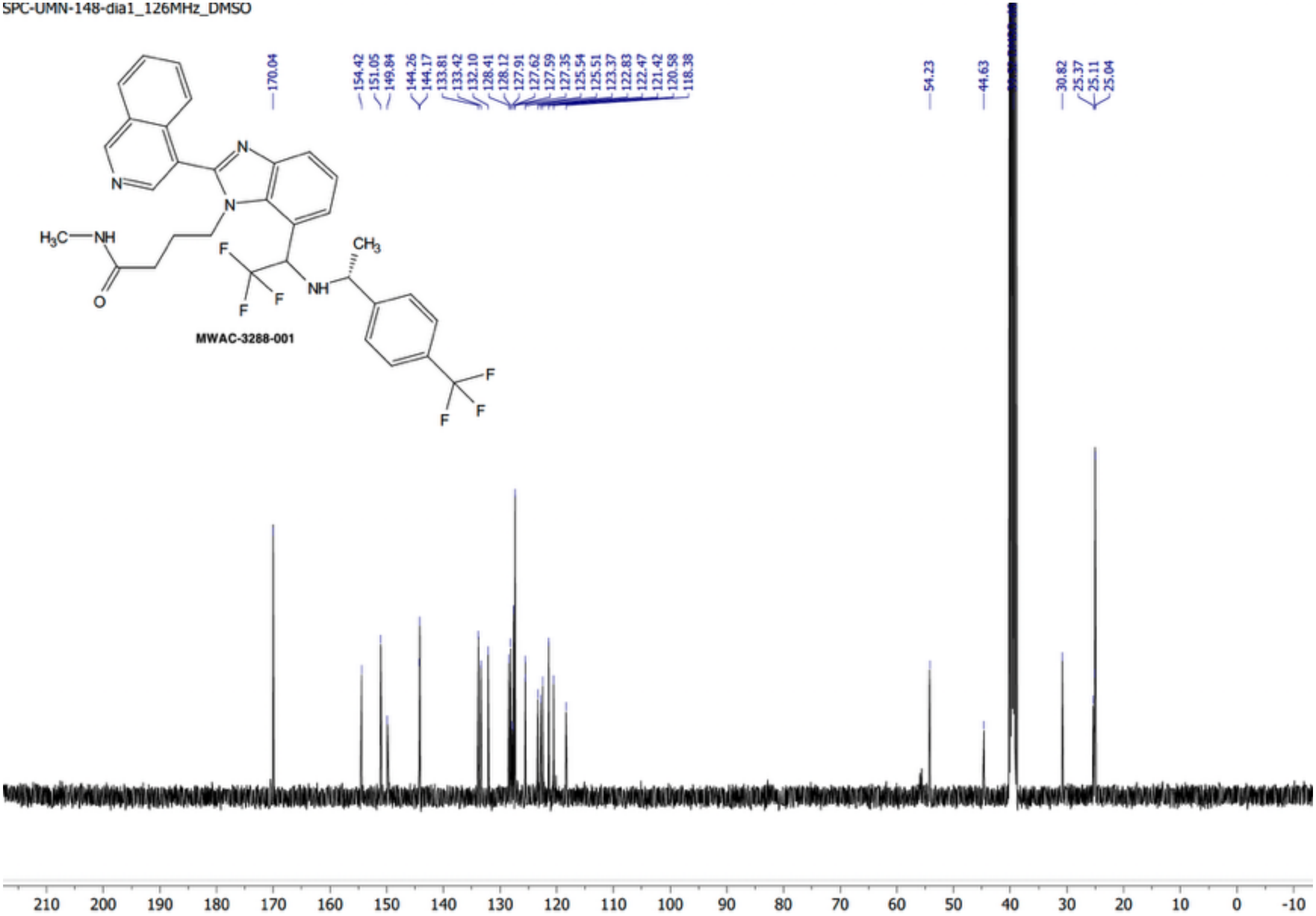

SPC-UMN-148-dia1_126MHz_DMSO
170.04
154.42
151.05
149.84
144.26
144.17
133.81
133.42
132.10
128.41
128.12
127.91
127.62
127.59
127.35
125.54
125.51
123.37
122.83
122.47
121.42
120.58
118.38
54.23
44.63
30.82
25.37
25.11
25.04
N
N
N
$H_3C$
NH
O
F
F
F
NH
$CH_3$
F
F
F
MWAC-3288-001
210 200 190 180 170 160 150 140 130 120 110 100 90 80 70 60 50 40 30 20 10 0 -10

SPC-UMN-148-dia2_400MHz_DMSO

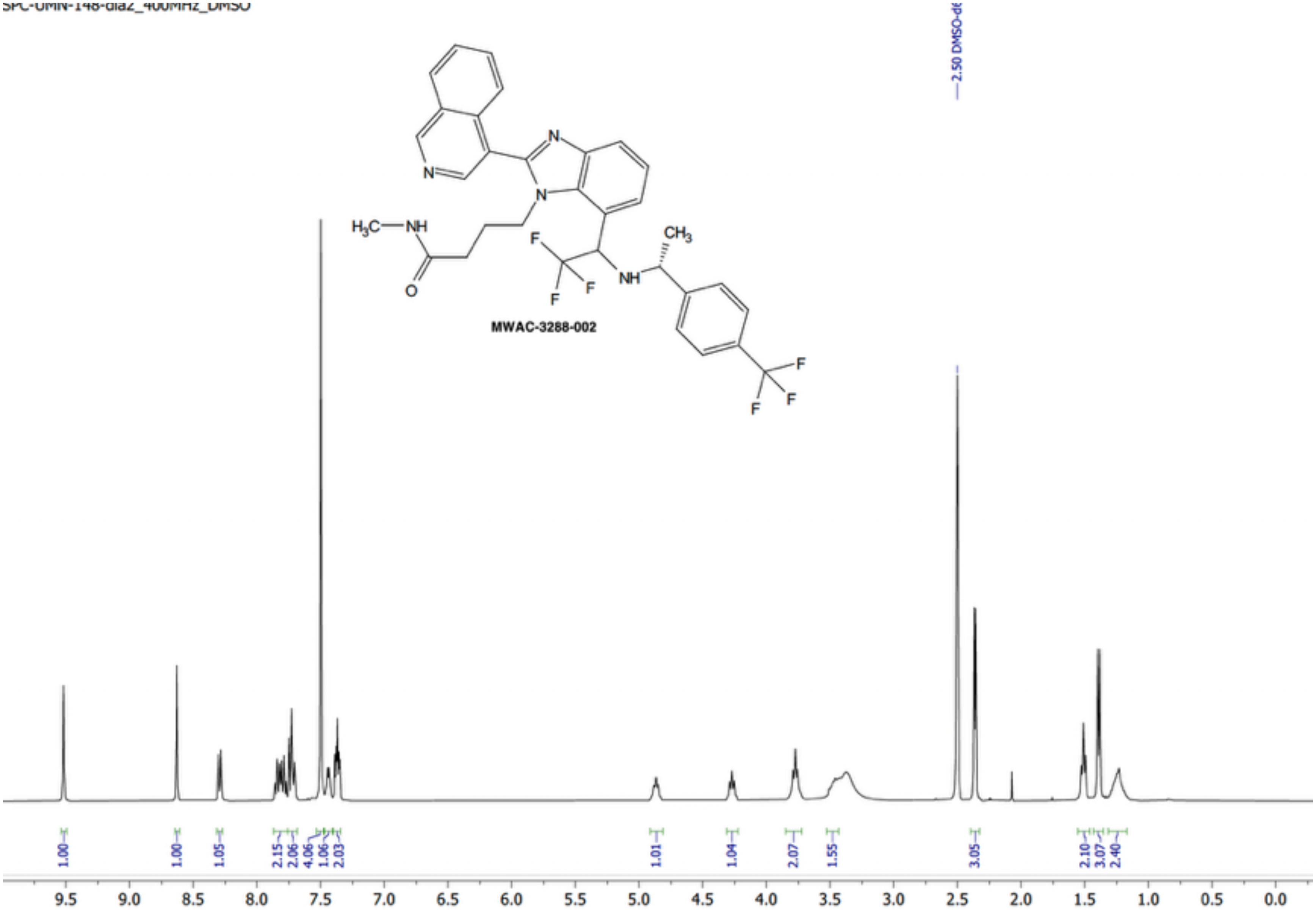

SPC-UMN-148-dia2_400MHz_DMSO

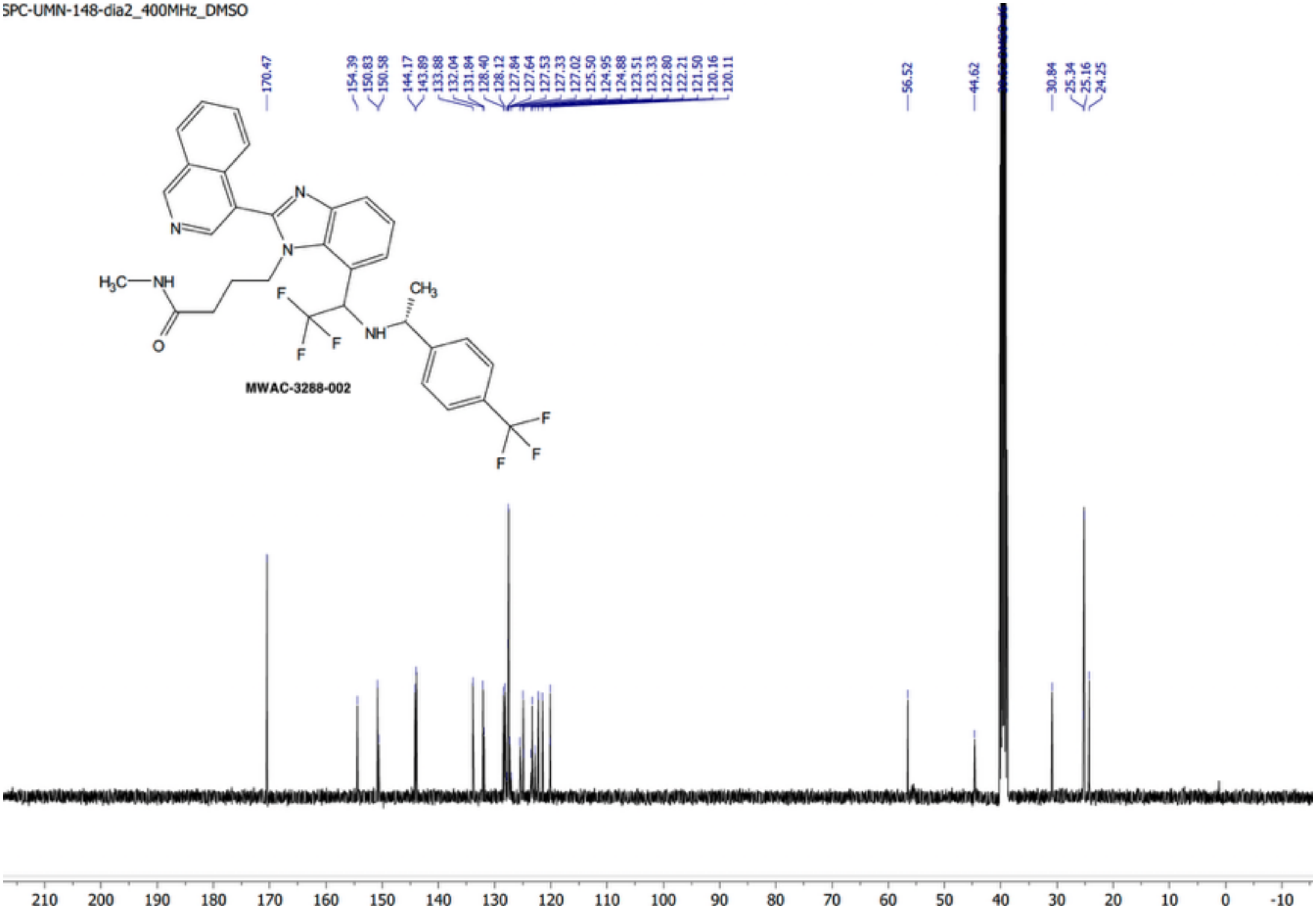

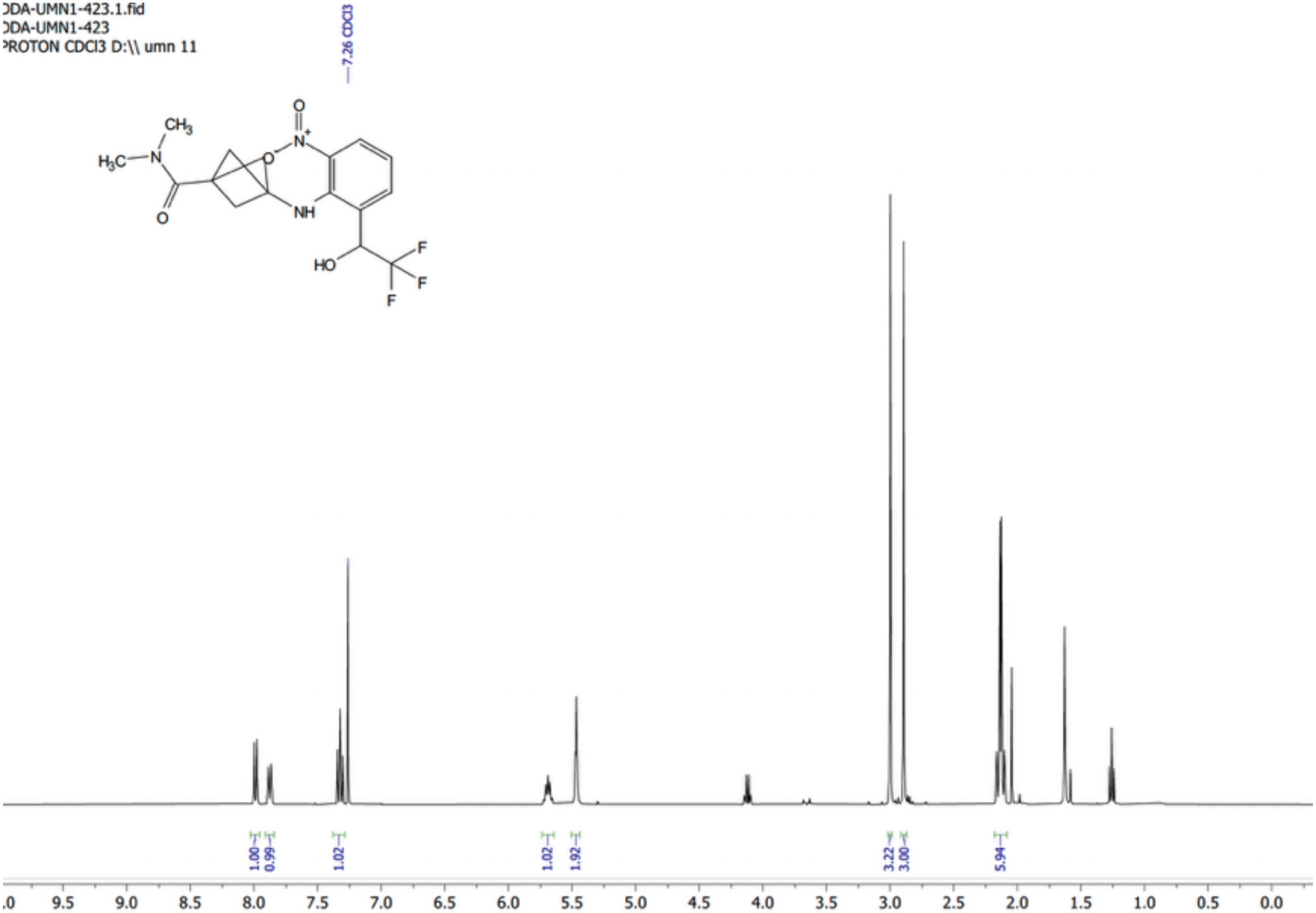

DDA-UMN1-423.1.fid
DDA-UMN1-423
PROTON CDCl3 D:\\ umn 11
7.26 CDCl3
$CH_3$
$H_3C$
N
O
O
$N^+$
$O^-$
NH
HO
F
F
F
1.00
0.99
1.02
1.02
1.92
3.22
3.00
5.94
.0 9.5 9.0 8.5 8.0 7.5 7.0 6.5 6.0 5.5 5.0 4.5 4.0 3.5 3.0 2.5 2.0 1.5 1.0 0.5 0.0

DDA-UMN1-427.1.fid
DDA-UMN1-427
PROTON CDCl3 D:\\ umn 44

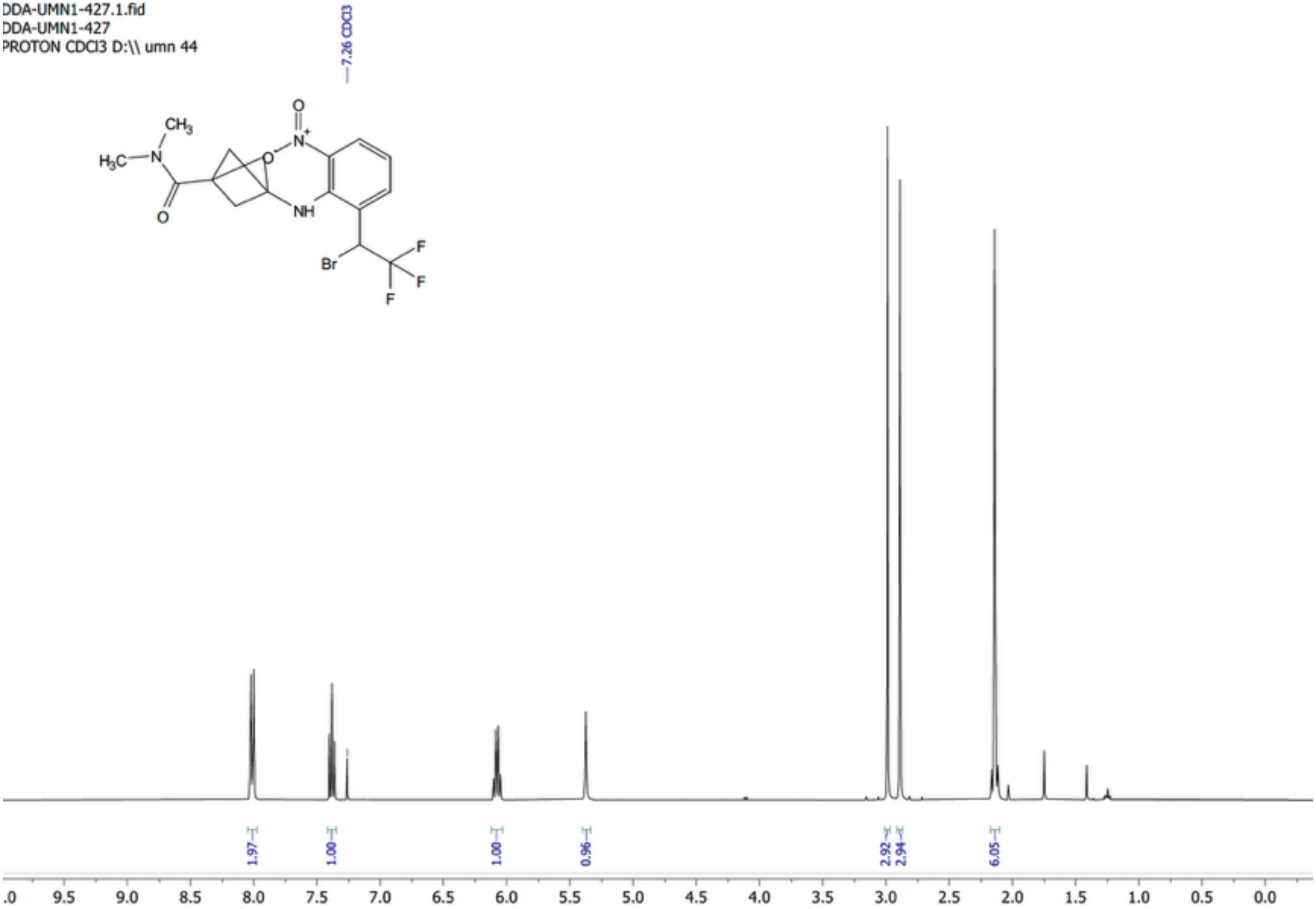

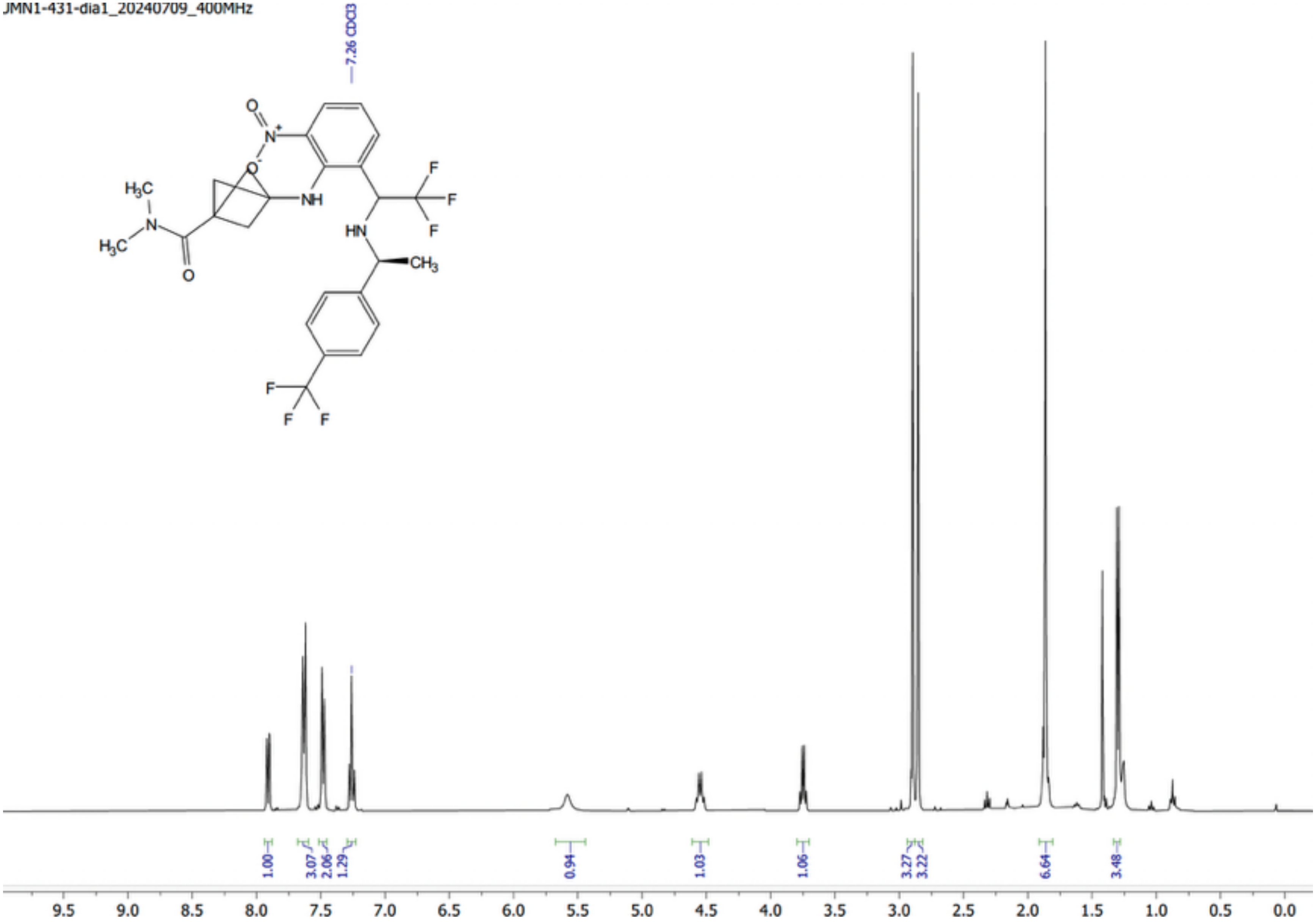

JMN1-431-dia1_20240709_400MHz
7.26 CDCl3
O
N+
O-
NH
H3C
N
H3C
O
F
F
F
HN
CH3
F
F
F
1.00
3.07
2.06
1.29
0.94
1.03
1.06
3.27
3.22
6.64
3.48
9.5 9.0 8.5 8.0 7.5 7.0 6.5 6.0 5.5 5.0 4.5 4.0 3.5 3.0 2.5 2.0 1.5 1.0 0.5 0.0

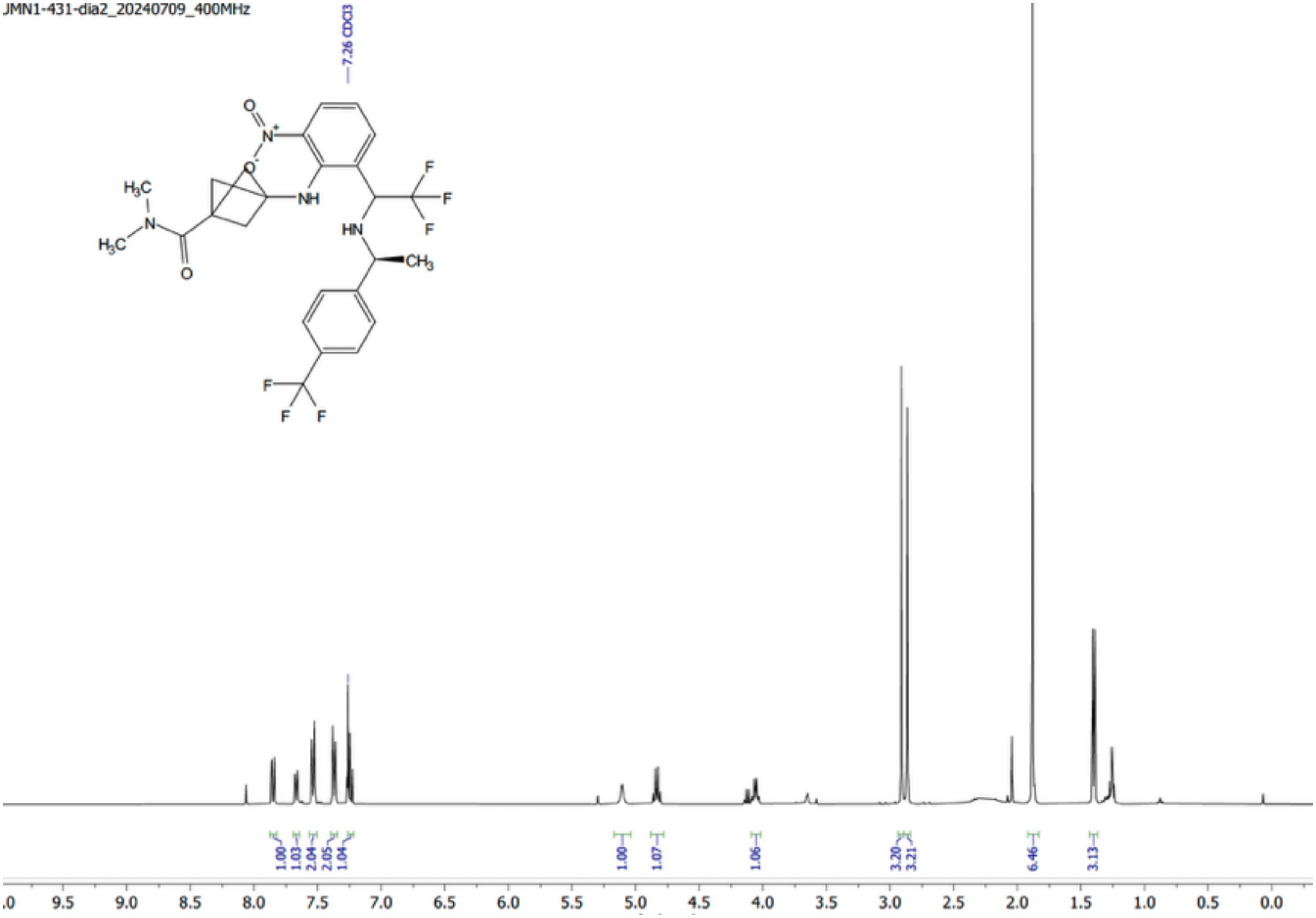

JMN1-431-dia2_20240709_400MHz
7.26 CDCl3
O
N+
O-
NH
F
F
F
HN
CH3
H3C
N
H3C
O
F
F
F
1.00
1.03
2.04
2.05
1.04
1.00
1.07
1.06
3.20
3.21
6.46
3.13
.0
9.5
9.0
8.5
8.0
7.5
7.0
6.5
6.0
5.5
5.0
4.5
4.0
3.5
3.0
2.5
2.0
1.5
1.0
0.5
0.0

SPC-UMN-188-dia1_400MHz_DMSO

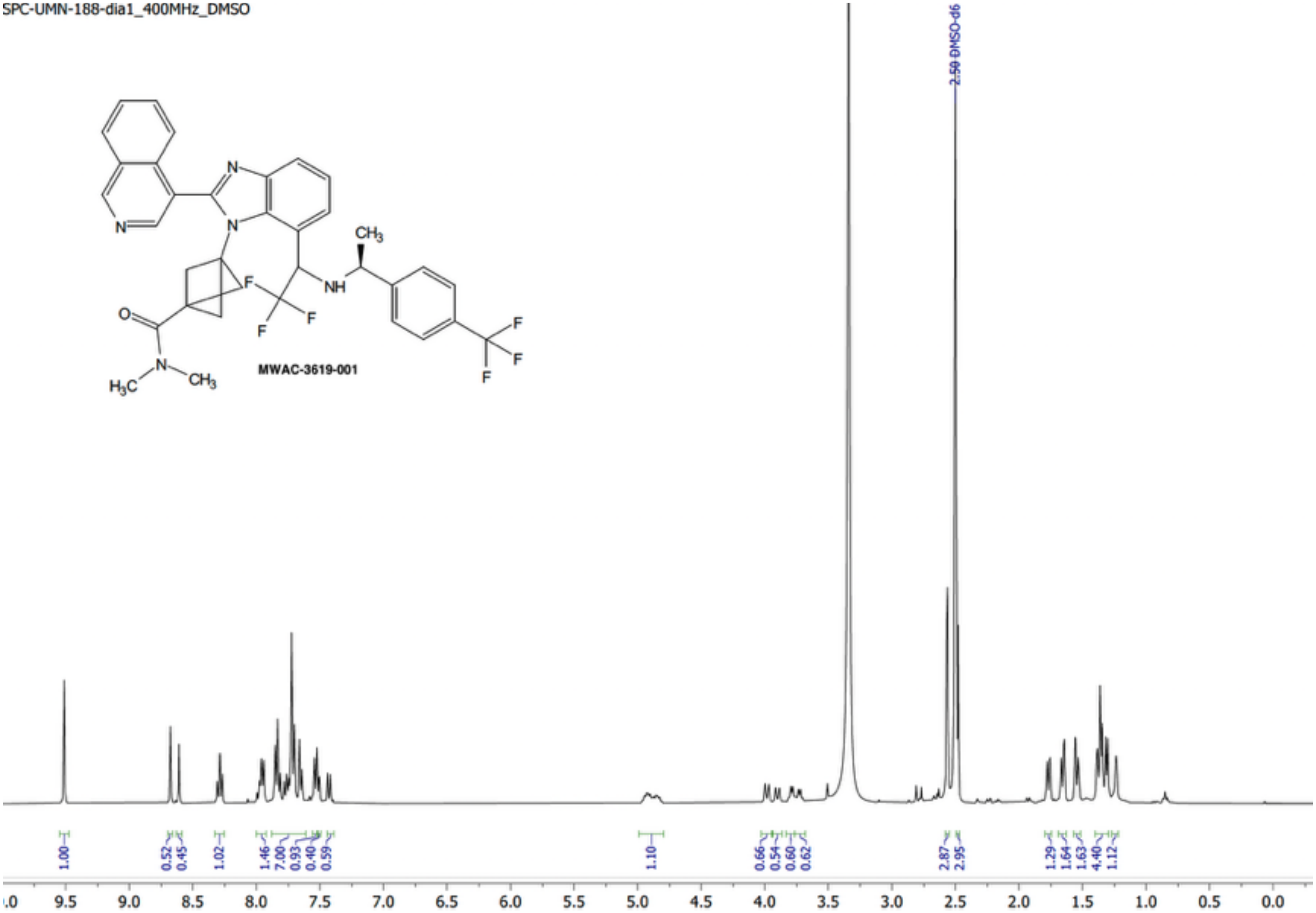

SPC-UMN-188-dia1_126MHz_DMSO

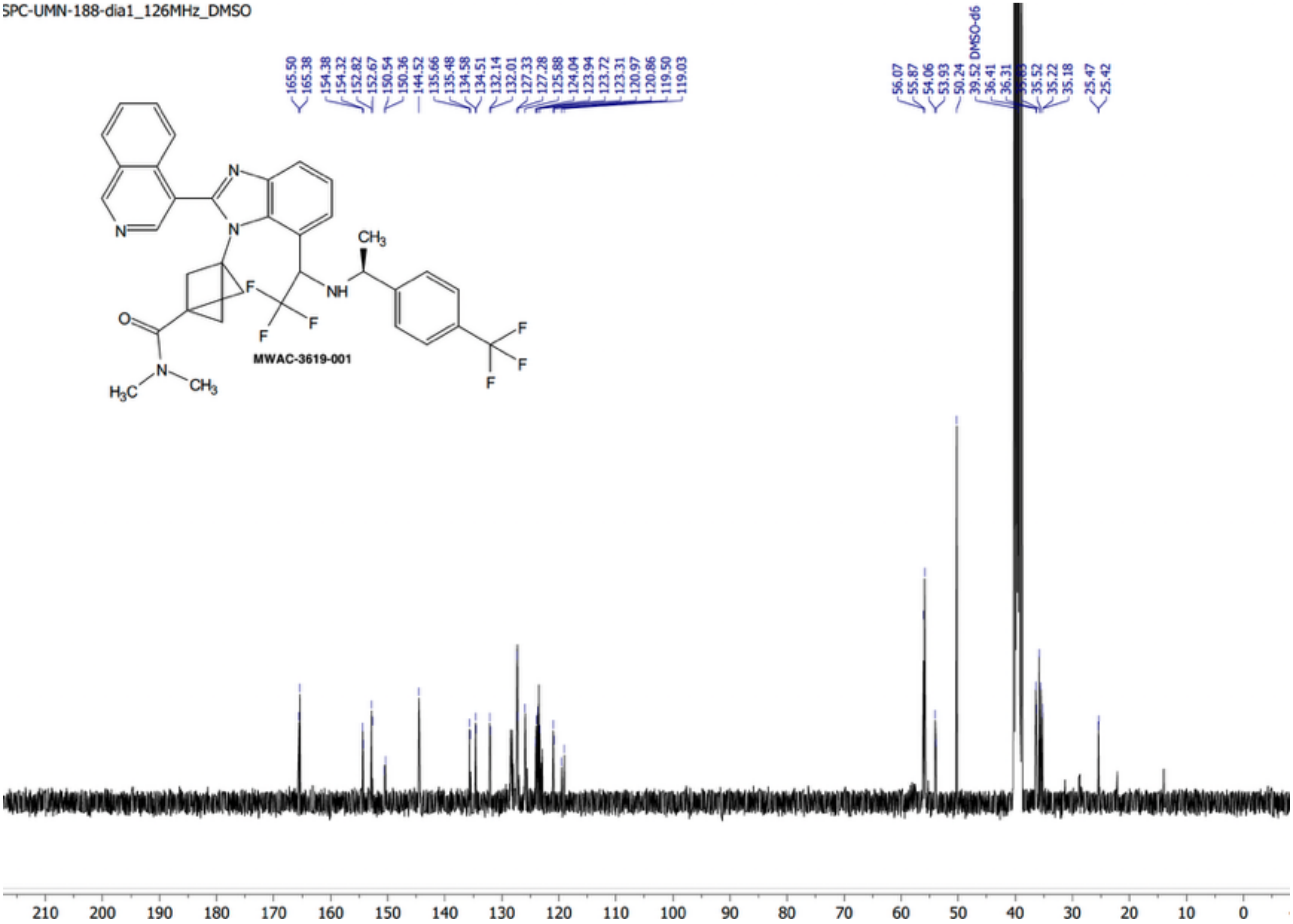

SPC-UMN-188-dia2_400MHz_DMSO

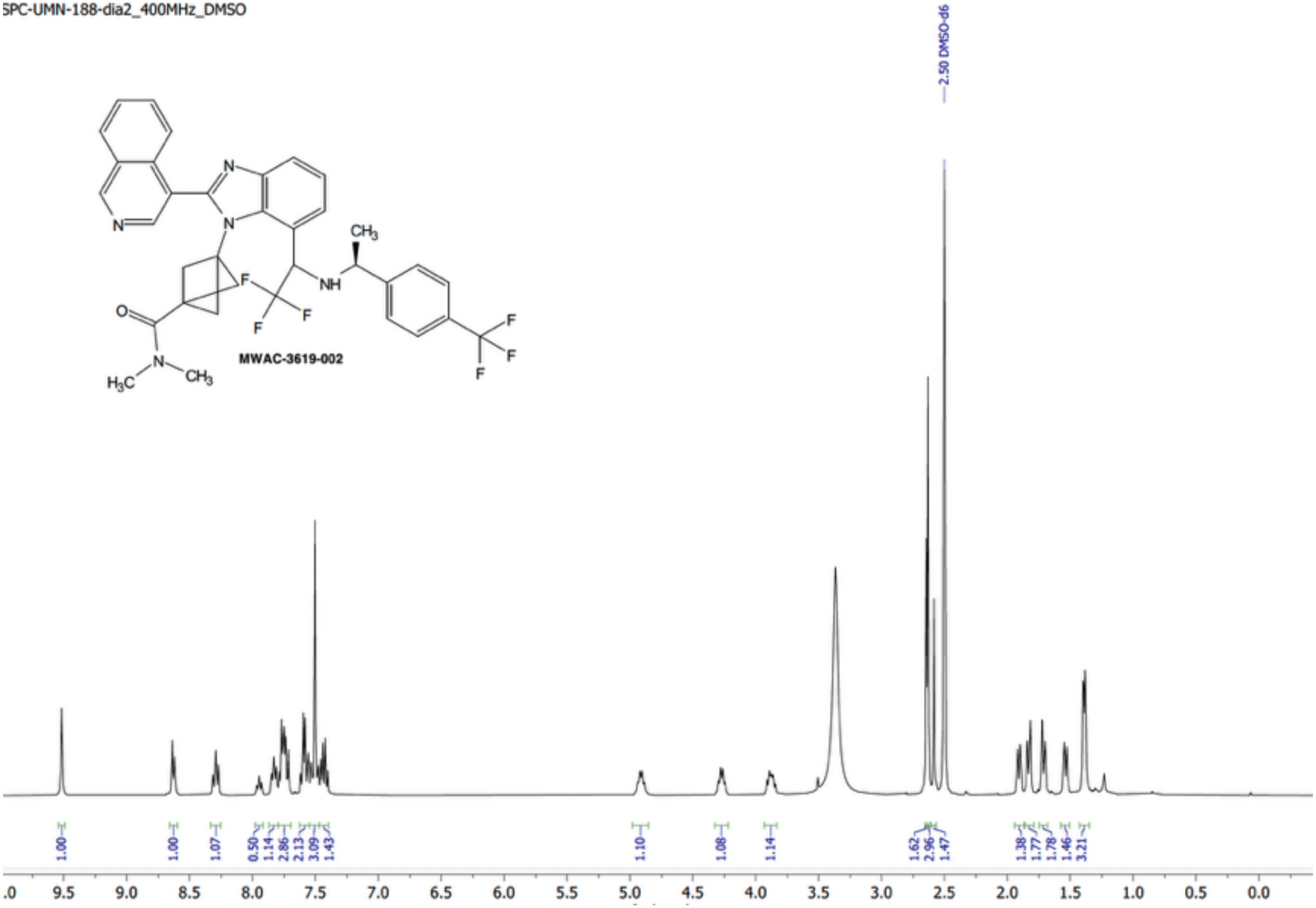

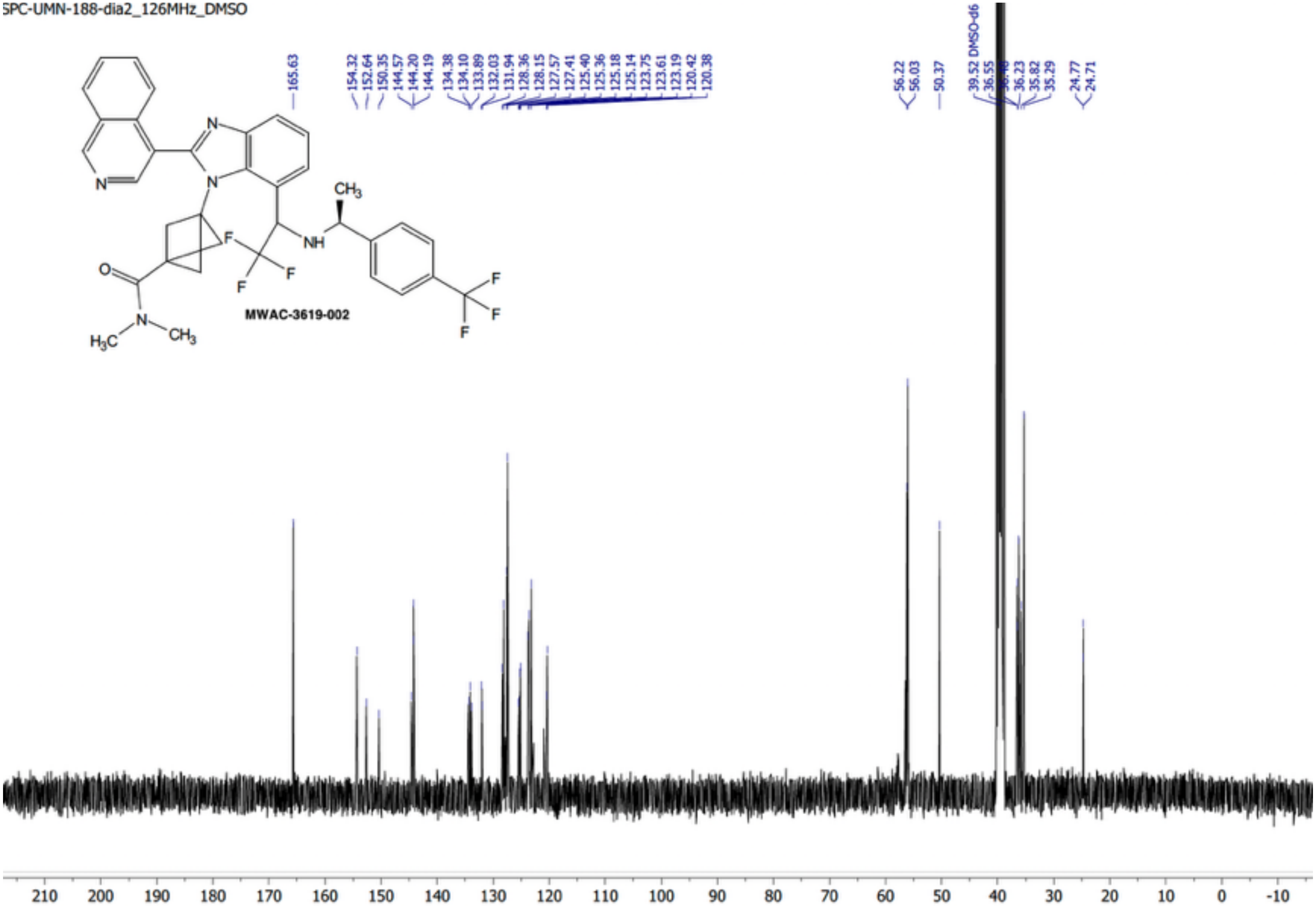

SPC-UMN-188-dia2_126MHz_DMSO
165.63
154.32
152.64
150.35
144.57
144.20
144.19
134.38
134.10
133.89
132.03
131.94
128.36
128.15
127.57
127.41
125.40
125.36
125.18
125.14
123.75
123.61
123.19
120.42
120.38
56.22
56.03
50.37
39.52 DMSO-d6
36.55
36.48
36.23
35.82
35.29
24.77
24.71
N
N
N
$CH_3$
NH
F
F
F
F
F
F
O
N
$H_3C$
$CH_3$
MWAC-3619-002
210 200 190 180 170 160 150 140 130 120 110 100 90 80 70 60 50 40 30 20 10 0 -10

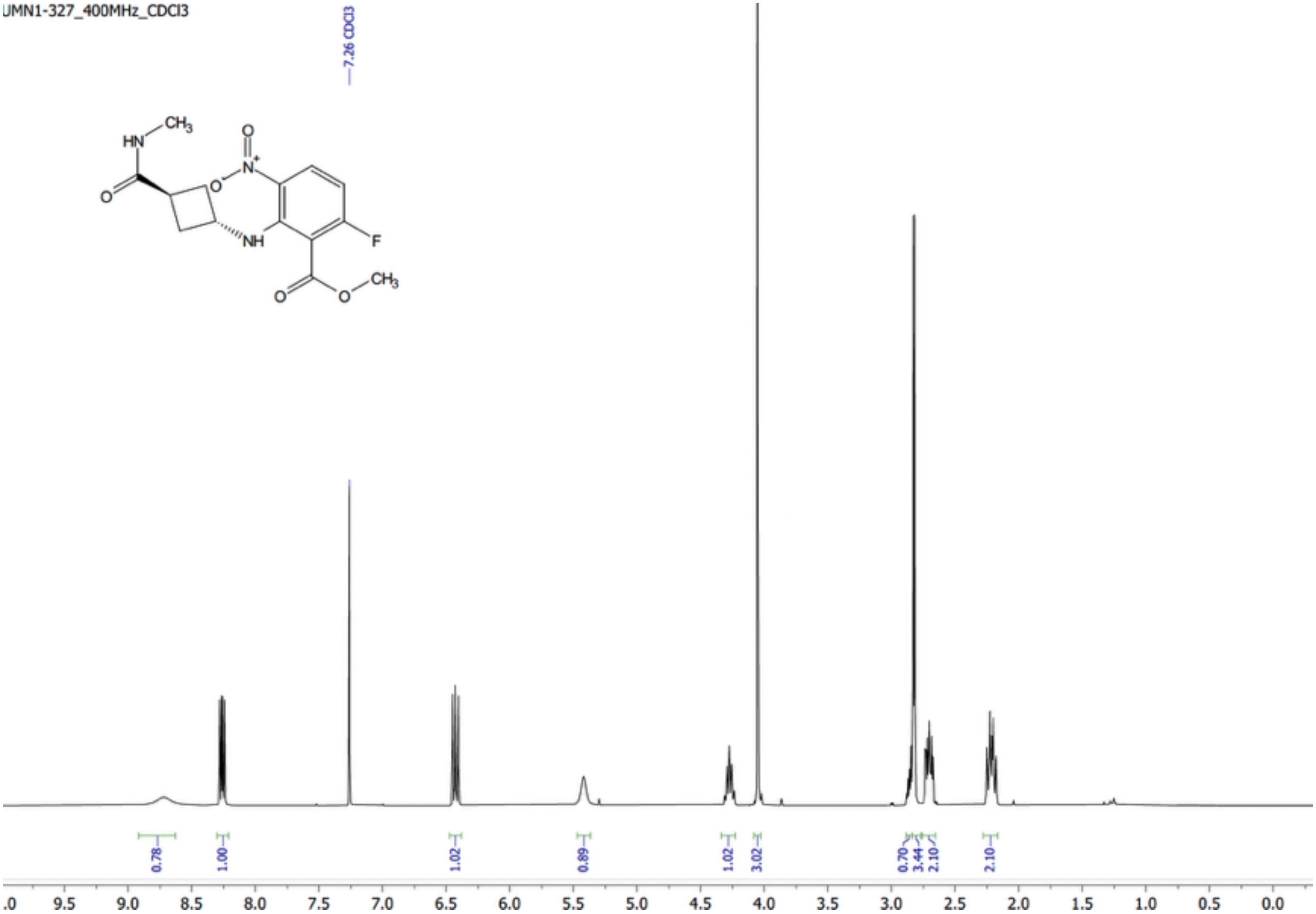

JMN1-327_400MHz_CDCl3
7.26 CDCl3
HN
$CH_3$
O
O
$N^+$
$O^-$
NH
F
O
O
$CH_3$
0.78
1.00
1.02
0.89
1.02
3.02
0.70
3.44
2.10
2.10
.0 9.5 9.0 8.5 8.0 7.5 7.0 6.5 6.0 5.5 5.0 4.5 4.0 3.5 3.0 2.5 2.0 1.5 1.0 0.5 0.0

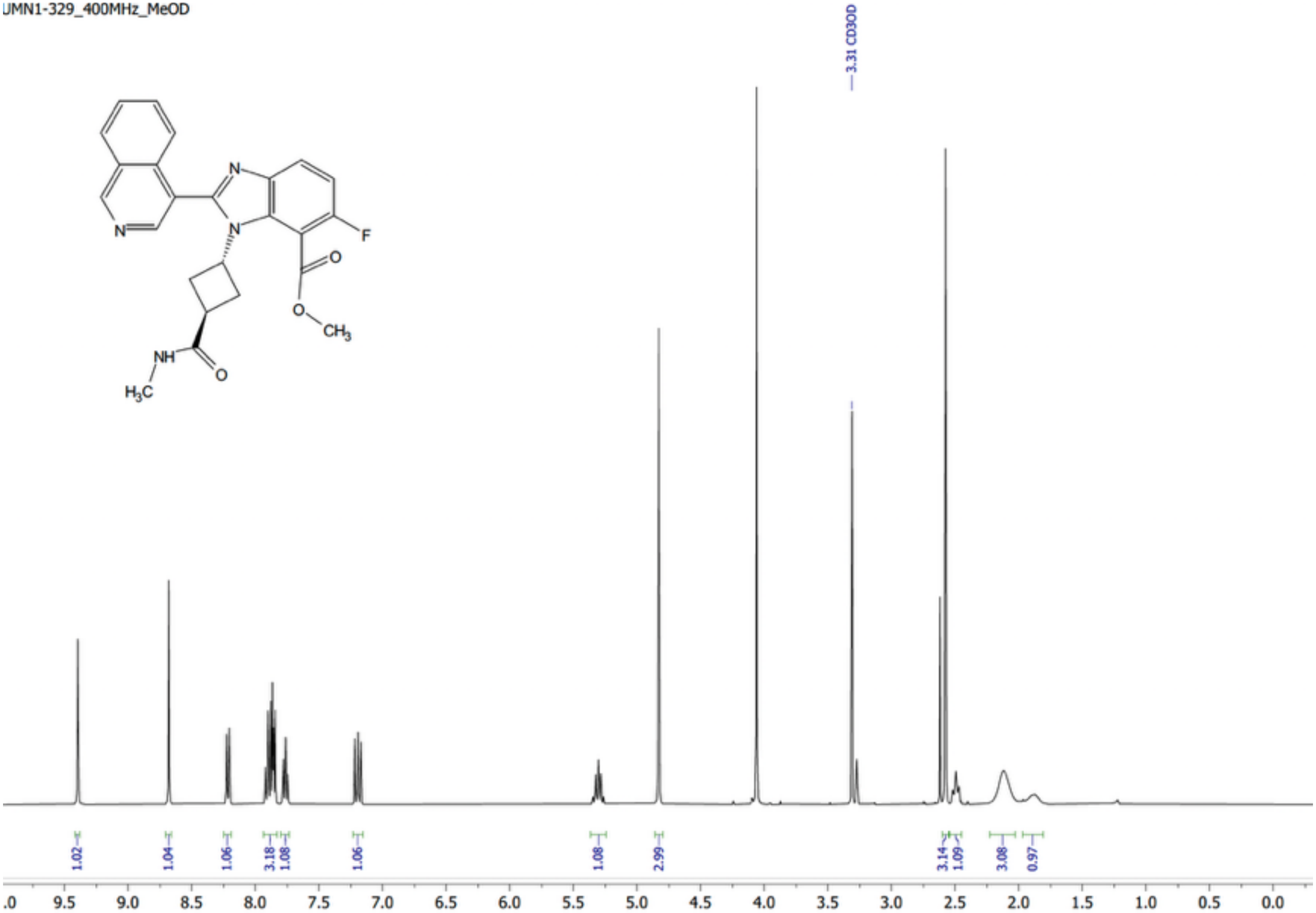

UMN1-329_400MHz_MeOD
3.31 CD3OD
N
N
N
F
O
O
$CH_3$
NH
O
$H_3C$
1.02
1.04
1.06
3.18
1.08
1.06
1.08
2.99
3.14
1.09
3.08
0.97
.0 9.5 9.0 8.5 8.0 7.5 7.0 6.5 6.0 5.5 5.0 4.5 4.0 3.5 3.0 2.5 2.0 1.5 1.0 0.5 0.0

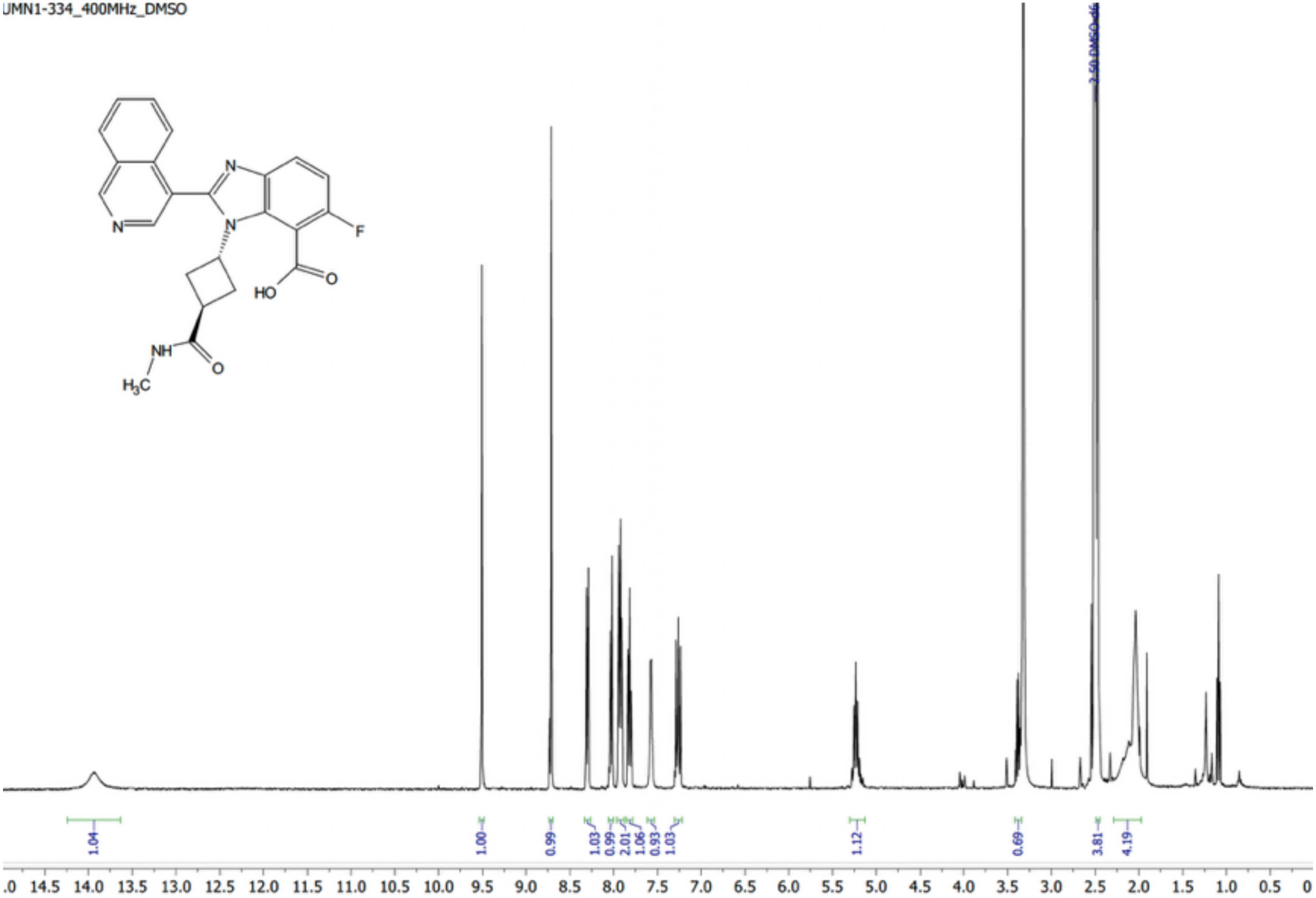

UMN1-334_400MHz_DMSO
2.50 DMSO-d6
N
N
N
F
O
HO
NH
O
H₃C
1.04
1.00
0.99
1.03
0.99
2.01
1.06
0.93
1.03
1.12
0.69
3.81
4.19
.0 14.5 14.0 13.5 13.0 12.5 12.0 11.5 11.0 10.5 10.0 9.5 9.0 8.5 8.0 7.5 7.0 6.5 6.0 5.5 5.0 4.5 4.0 3.5 3.0 2.5 2.0 1.5 1.0 0.5 0

SPC-UMN-144_400MHz_DMSO

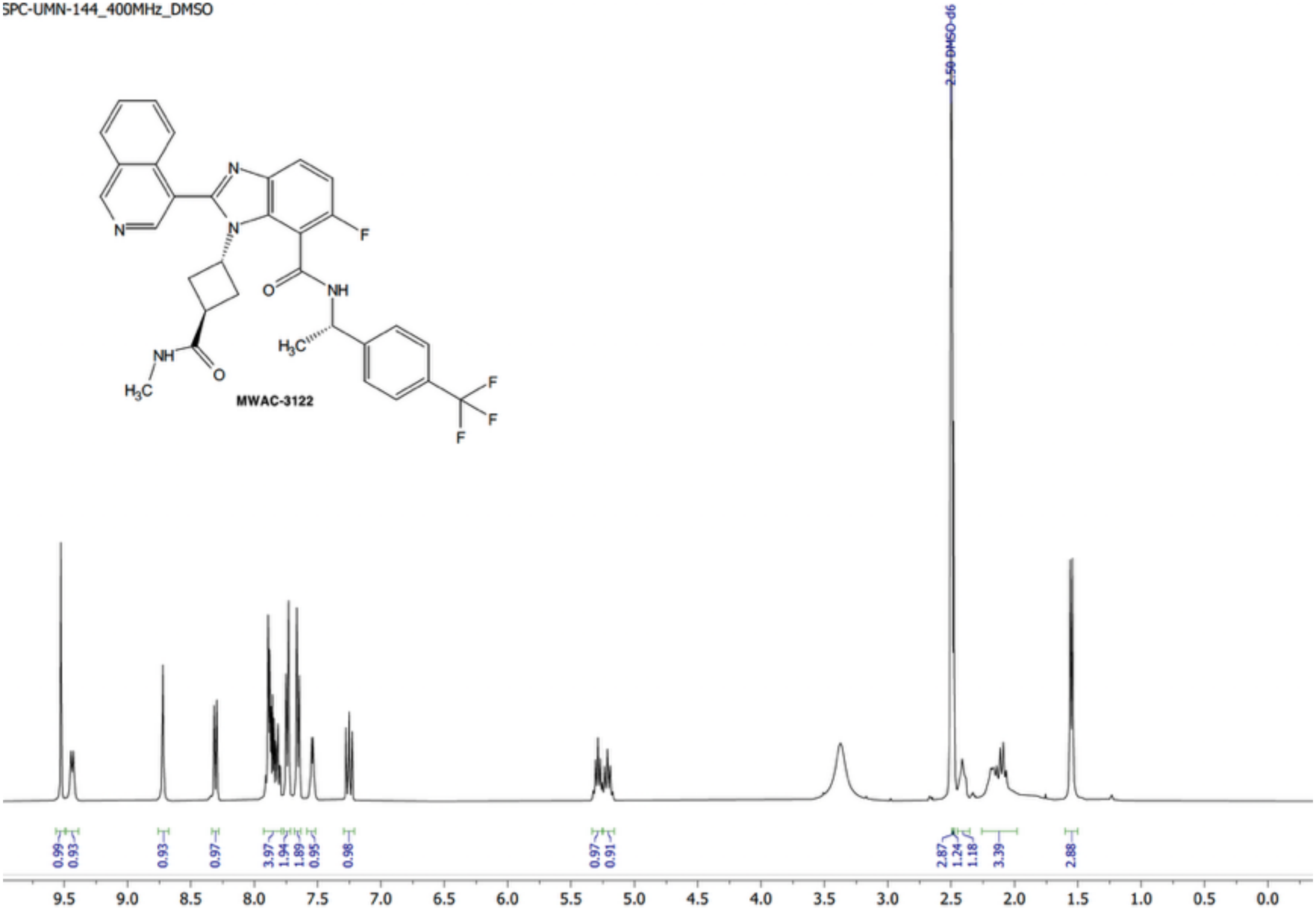

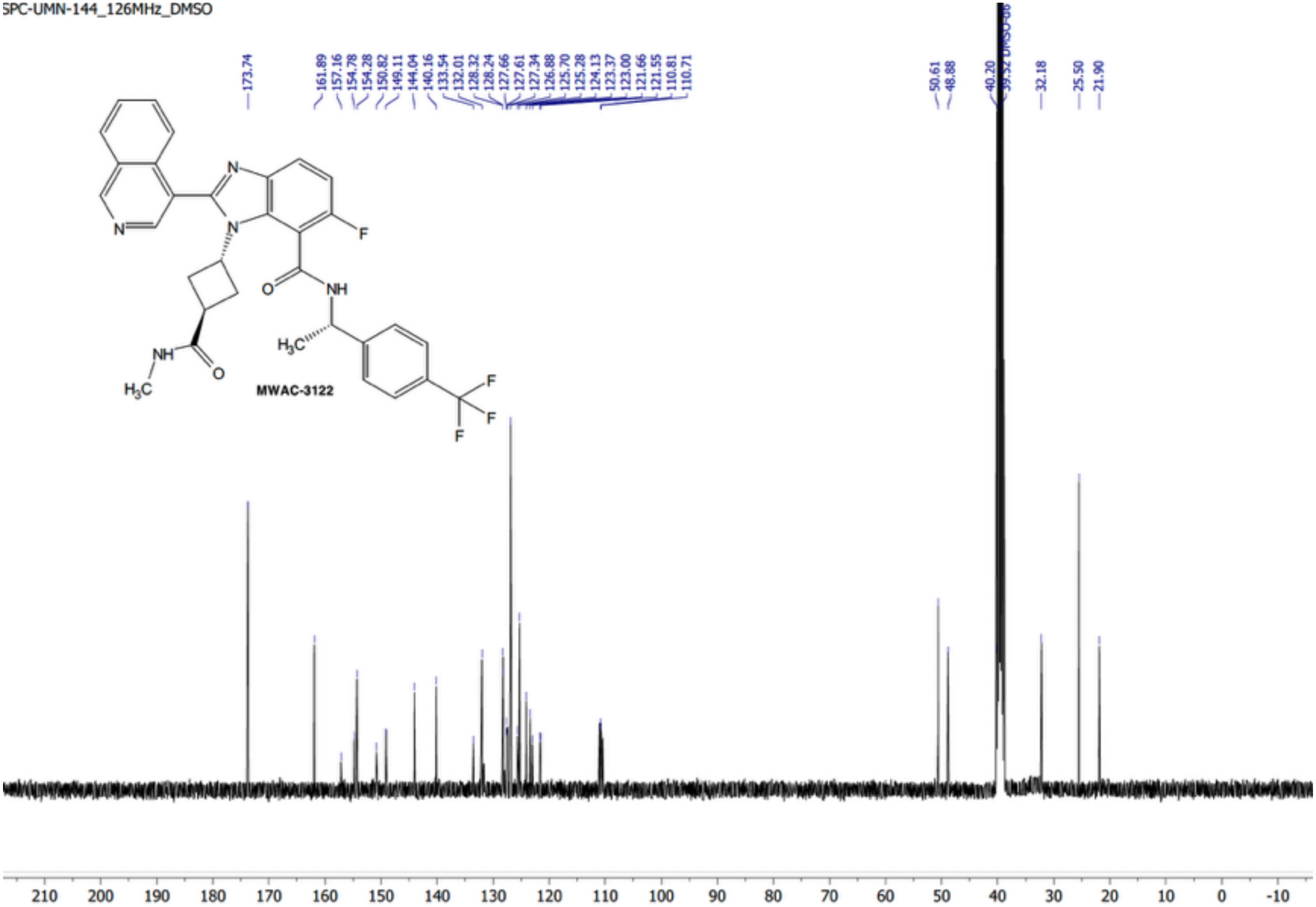

SPC-UMN-144_126MHz_DMSO
173.74
161.89
157.16
154.78
154.28
150.82
149.11
144.04
140.16
133.54
132.01
128.32
128.24
127.66
127.61
127.34
126.88
125.70
125.28
124.13
123.37
123.00
121.66
121.55
110.81
110.71
50.61
48.88
40.20
39.52 DMSO-d6
32.18
25.50
21.90
N
N
N
F
O
NH
$H_3C$
NH
O
$H_3C$
F
F
F
MWAC-3122
210 200 190 180 170 160 150 140 130 120 110 100 90 80 70 60 50 40 30 20 10 0 -10

DDA-UMN1-716.1.fid
DDA-UMN1-716
PROTON CDCl3 D:\\ umn 30

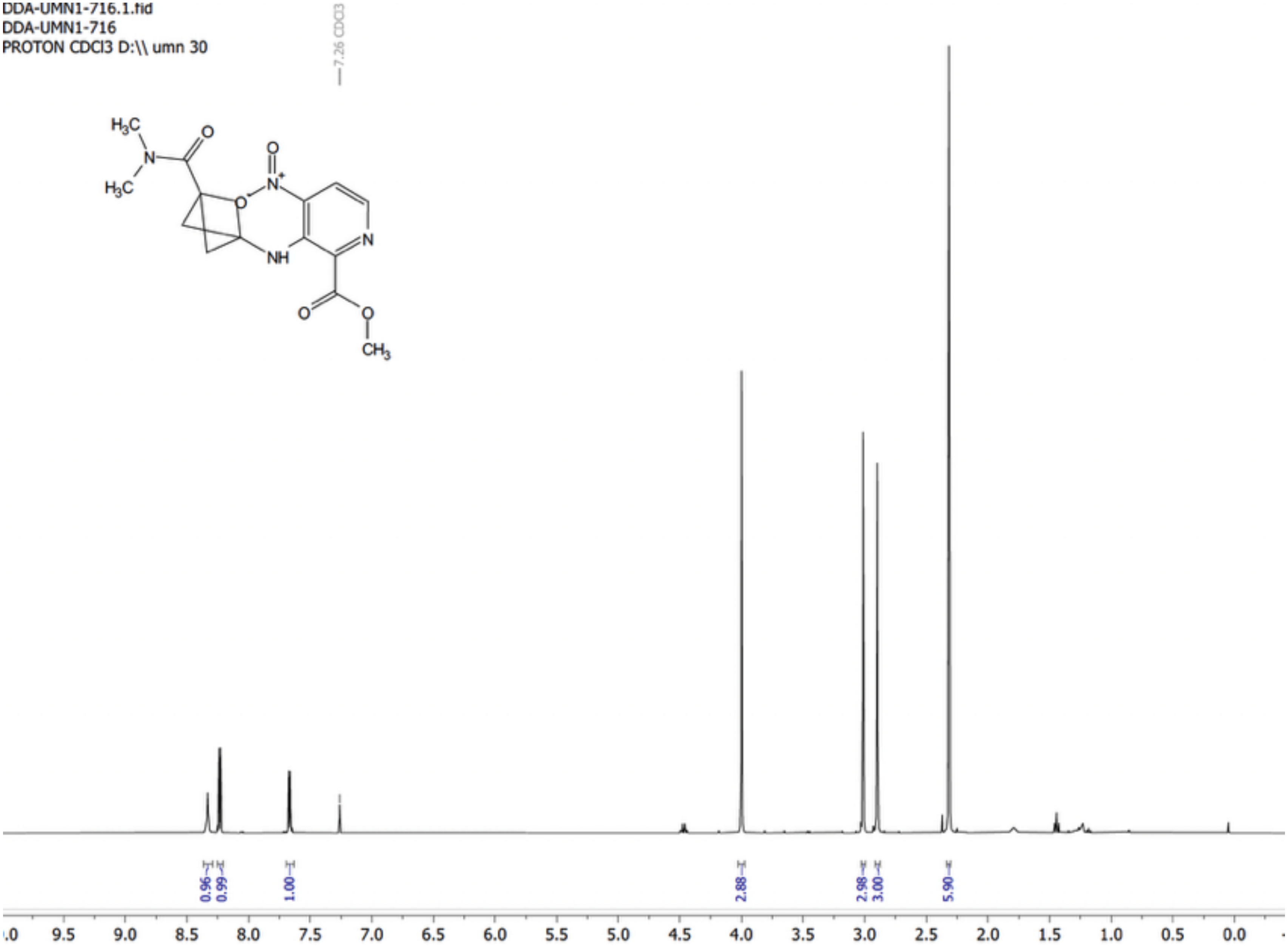

DDA-UMN1-727.1.fid
DDA-UMN1-727
PROTON CDCl3 D:\\ umn 43

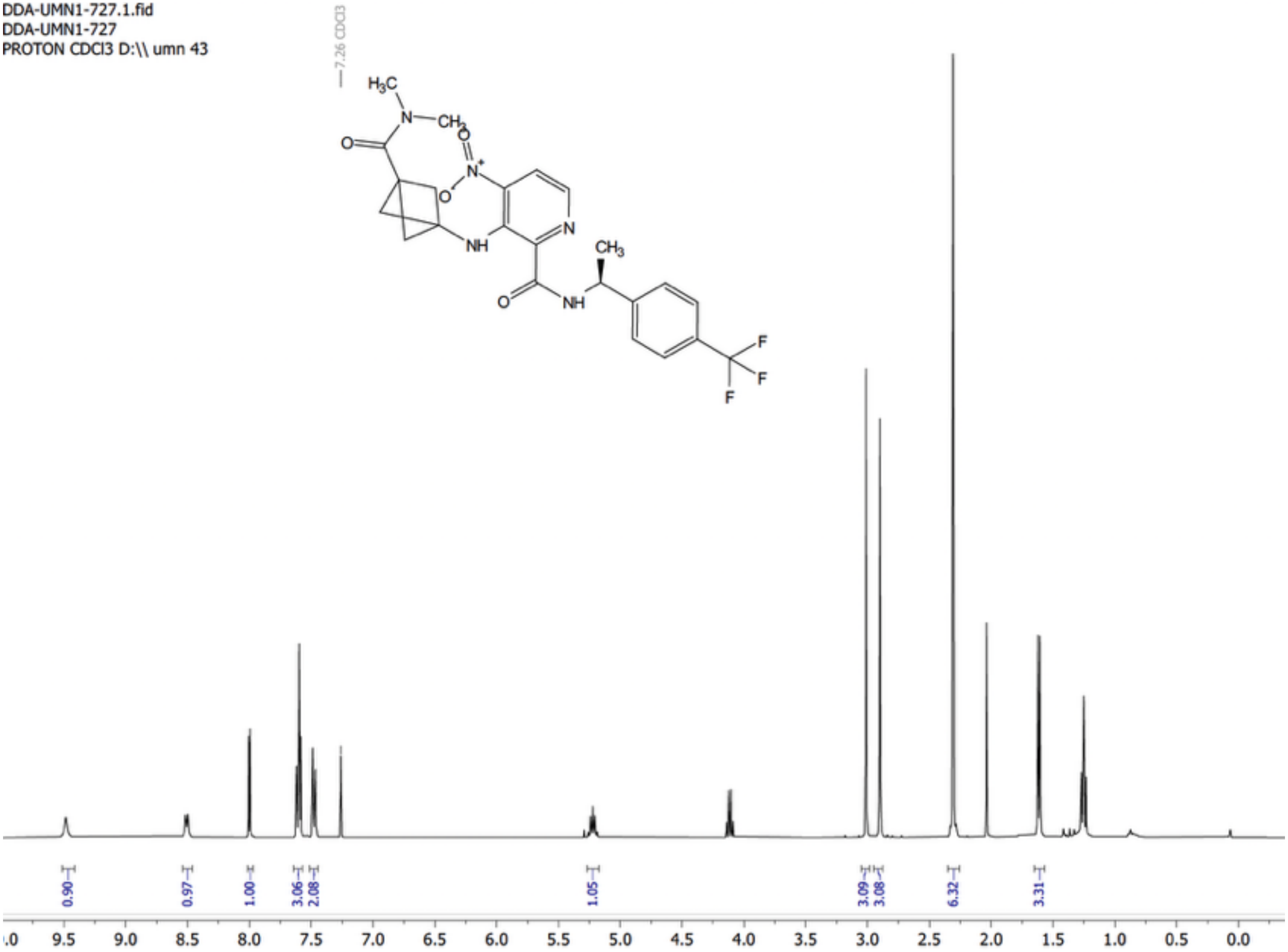

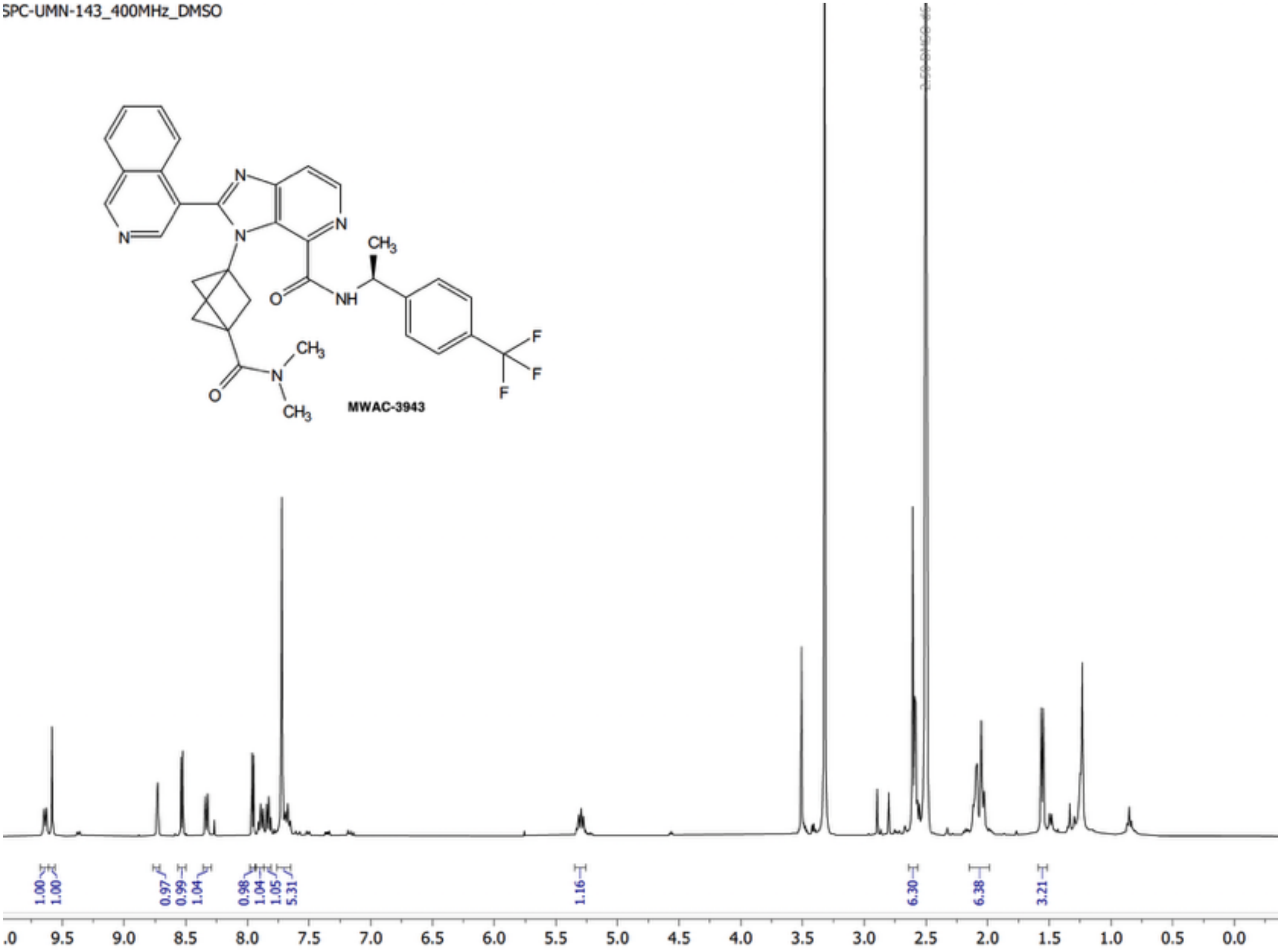

SPC-UMN-143_400MHz_DMSO
2.50 DMSO-d6
N
N
N
N
$CH_3$
O
NH
F
F
F
$CH_3$
N
O
$CH_3$
MWAC-3943
1.00
1.00
0.97
0.99
1.04
0.98
1.04
1.05
5.31
1.16
6.30
6.38
3.21
.0 9.5 9.0 8.5 8.0 7.5 7.0 6.5 6.0 5.5 5.0 4.5 4.0 3.5 3.0 2.5 2.0 1.5 1.0 0.5 0.0

SPC-UMN-143_126MHz_DMSO

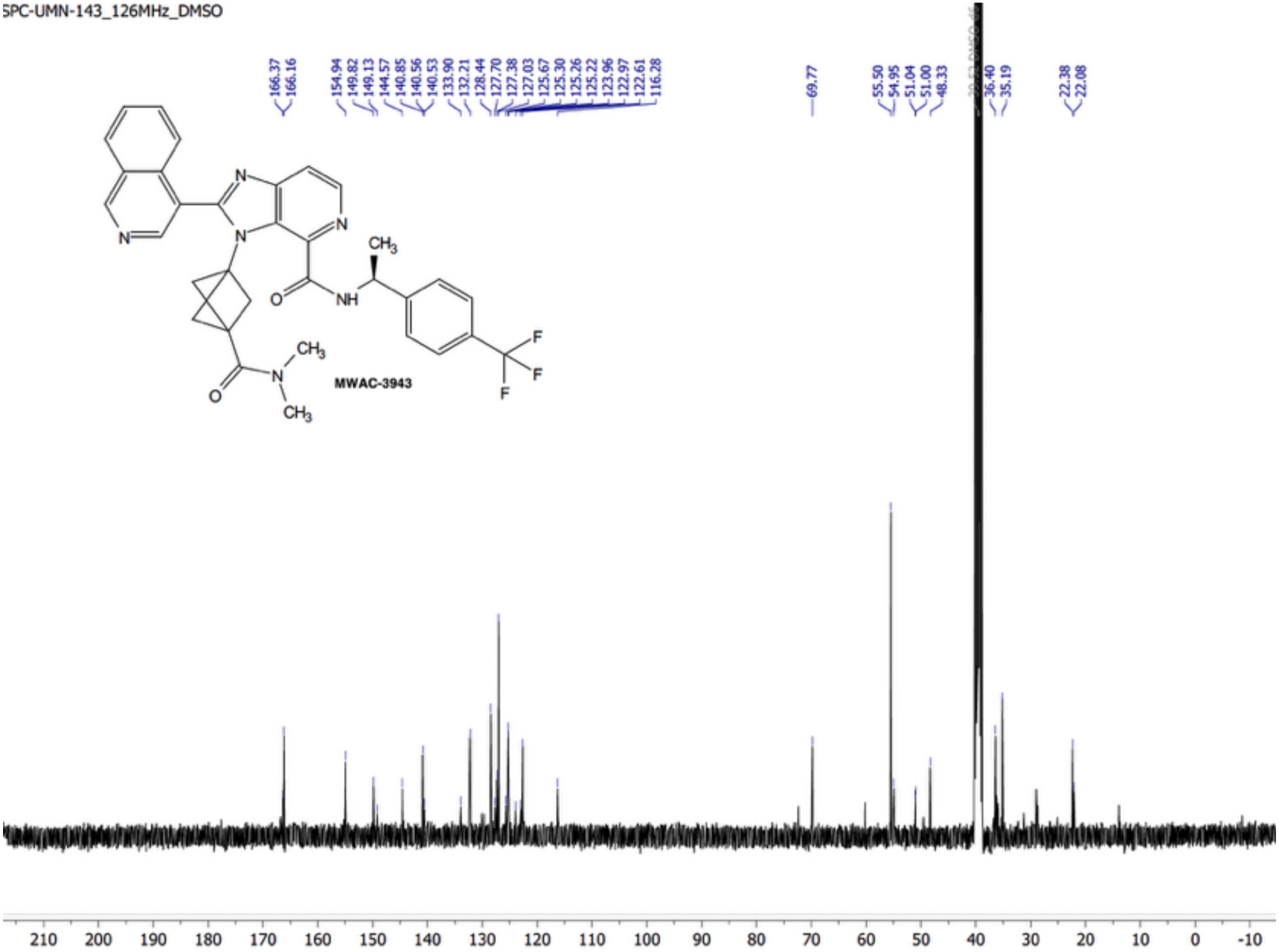

DDA-UMN1-754.1.fid
DDA-UMN1-754
PROTON CDCl3 D:\\ umn 22

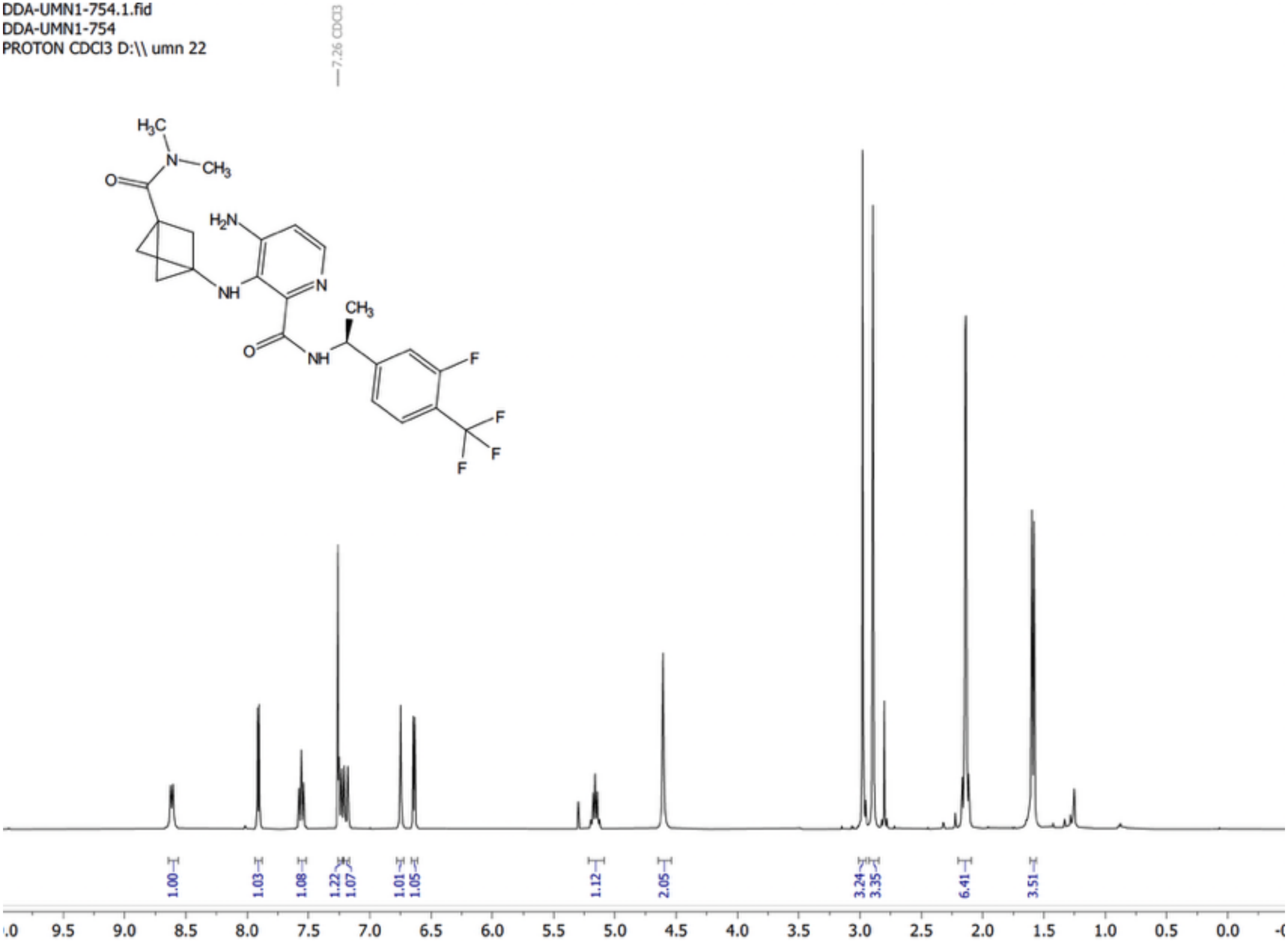

JMN-SPC-218_400MHz_DMSO

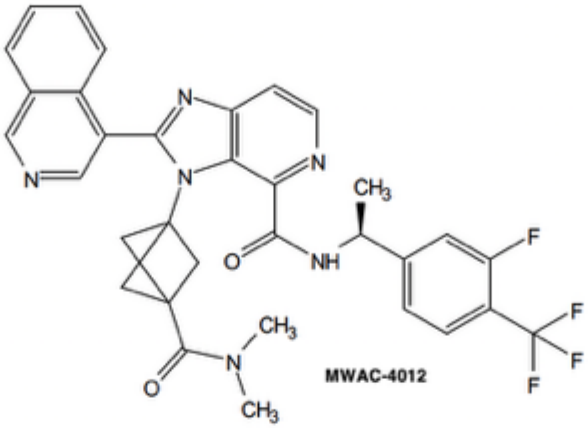


**MWAC-4012**

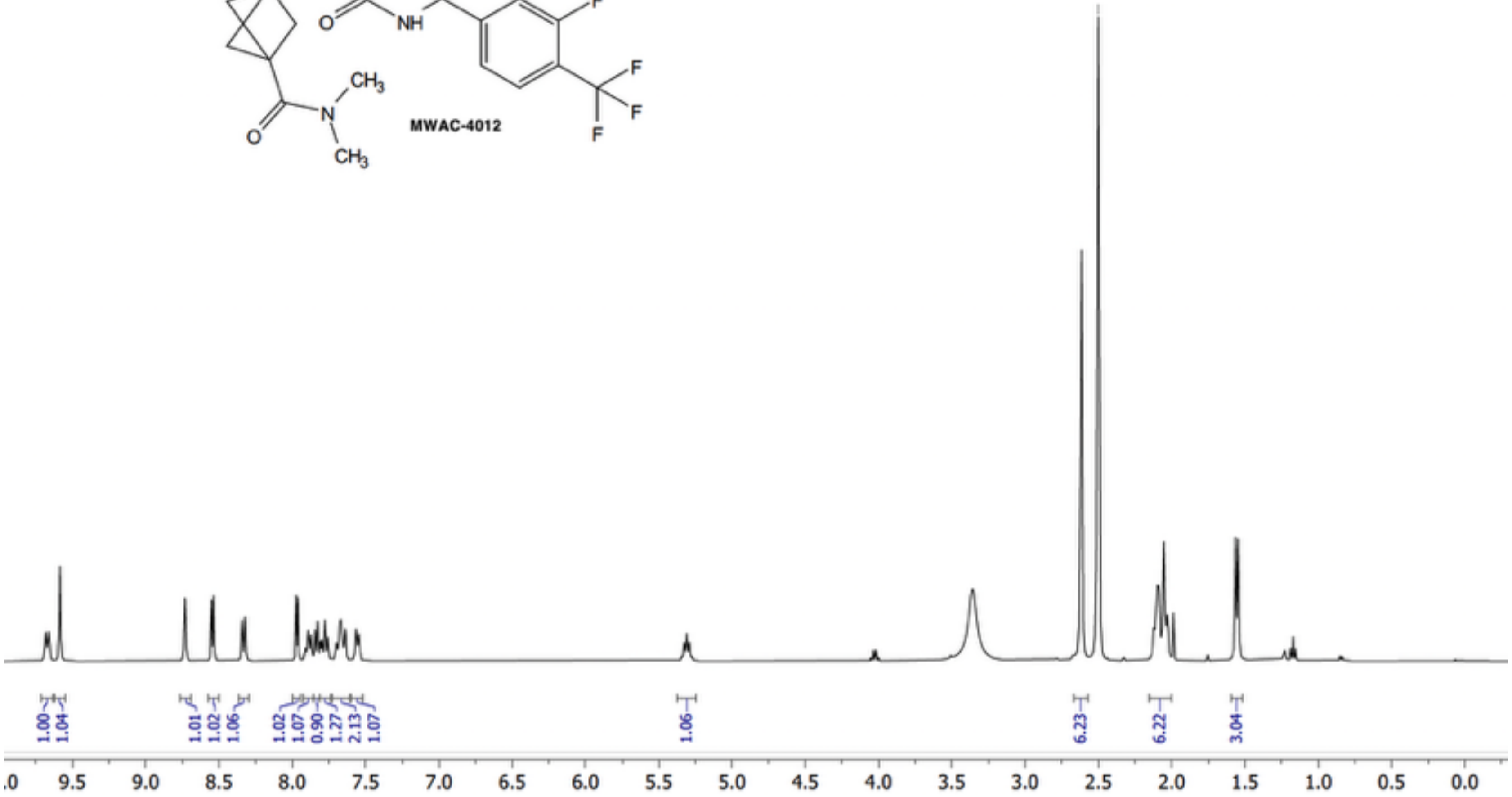

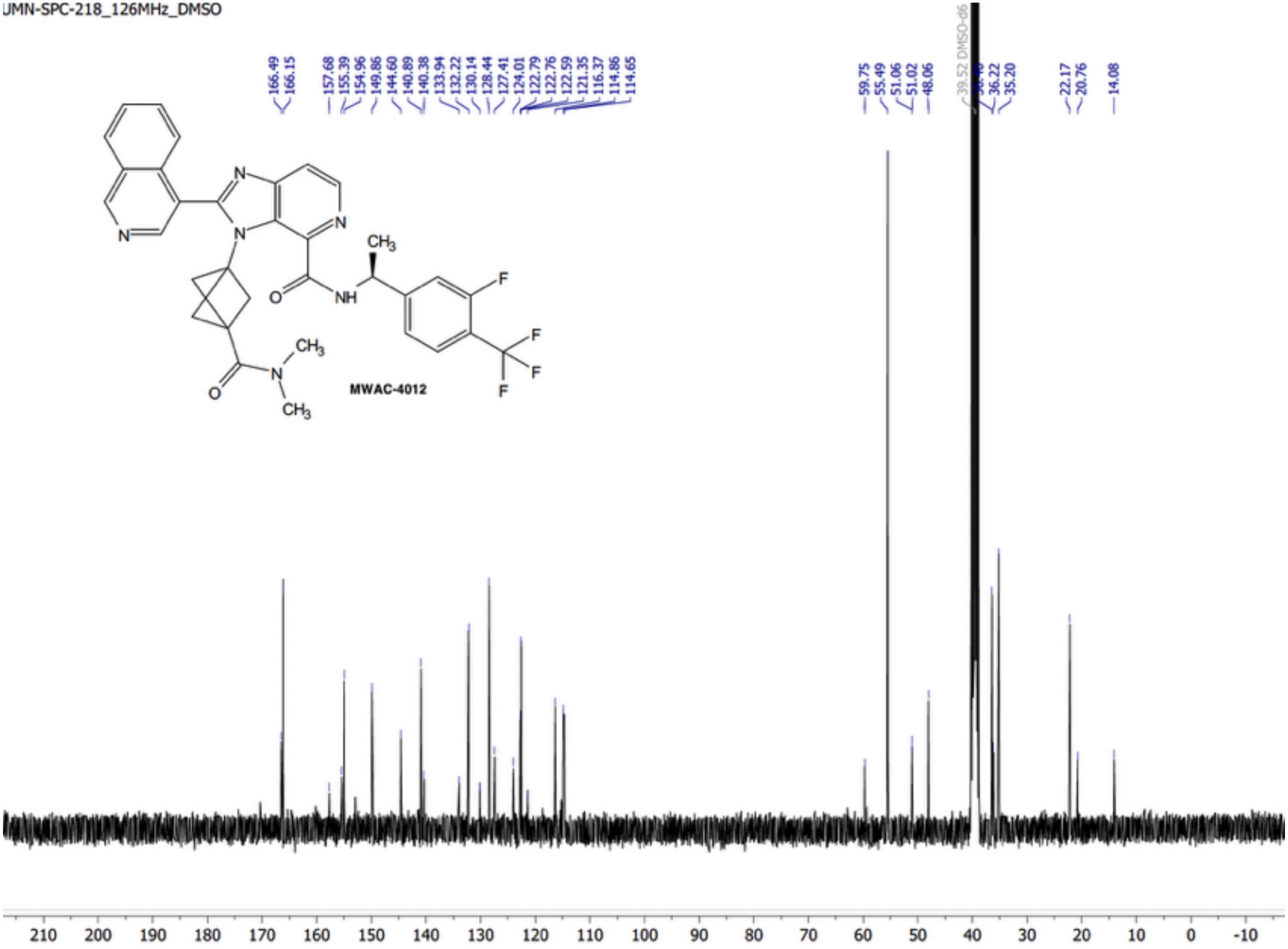

UMN-SPC-218_126MHz_DMSO
166.49
166.15
157.68
155.39
154.96
149.86
144.60
140.89
140.38
133.94
132.22
130.14
128.44
127.41
124.01
122.79
122.76
122.59
121.35
116.37
114.86
114.65
59.75
55.49
51.06
51.02
48.06
39.52 DMSO-d6
36.40
36.22
35.20
22.17
20.76
14.08
N
N
N
N
$CH_3$
O
NH
F
F
F
F
O
N
$CH_3$
$CH_3$
MWAC-4012
210 200 190 180 170 160 150 140 130 120 110 100 90 80 70 60 50 40 30 20 10 0 -10

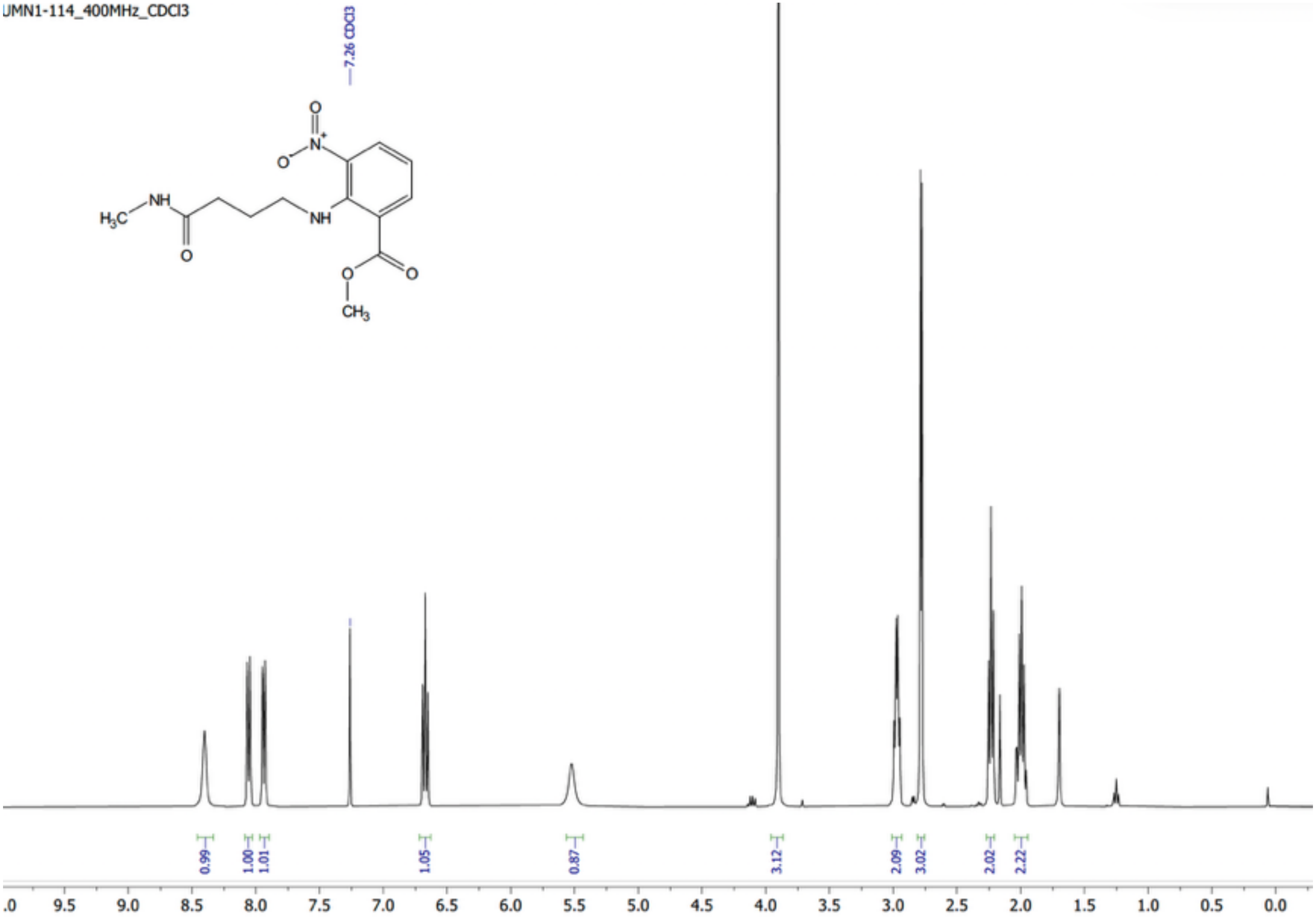

JMN1-114_400MHz_CDCl3
7.26 CDCl3
O
$N^+$
$O^-$
NH
$H_3C$
O
NH
O
O
$CH_3$
0.99
1.00
1.01
1.05
0.87
3.12
2.09
3.02
2.02
2.22
.0 9.5 9.0 8.5 8.0 7.5 7.0 6.5 6.0 5.5 5.0 4.5 4.0 3.5 3.0 2.5 2.0 1.5 1.0 0.5 0.0

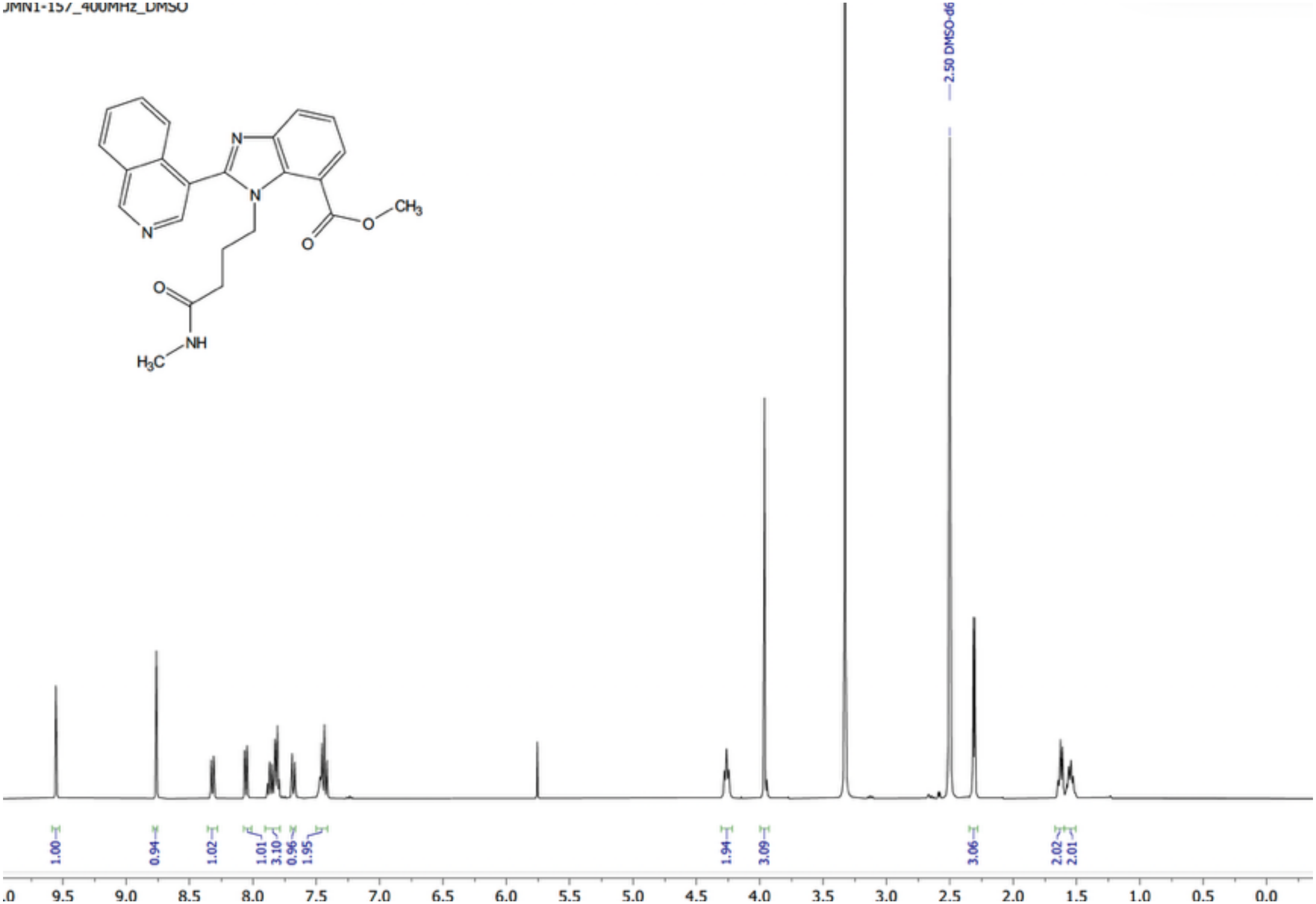

JMN1-157_400MHz_DMSO
2.50 DMSO-d6
N
N
N
O
O
$CH_3$
O
NH
$H_3C$
1.00
0.94
1.02
1.01
3.10
0.96
1.95
1.94
3.09
3.06
2.02
2.01
.0 9.5 9.0 8.5 8.0 7.5 7.0 6.5 6.0 5.5 5.0 4.5 4.0 3.5 3.0 2.5 2.0 1.5 1.0 0.5 0.0

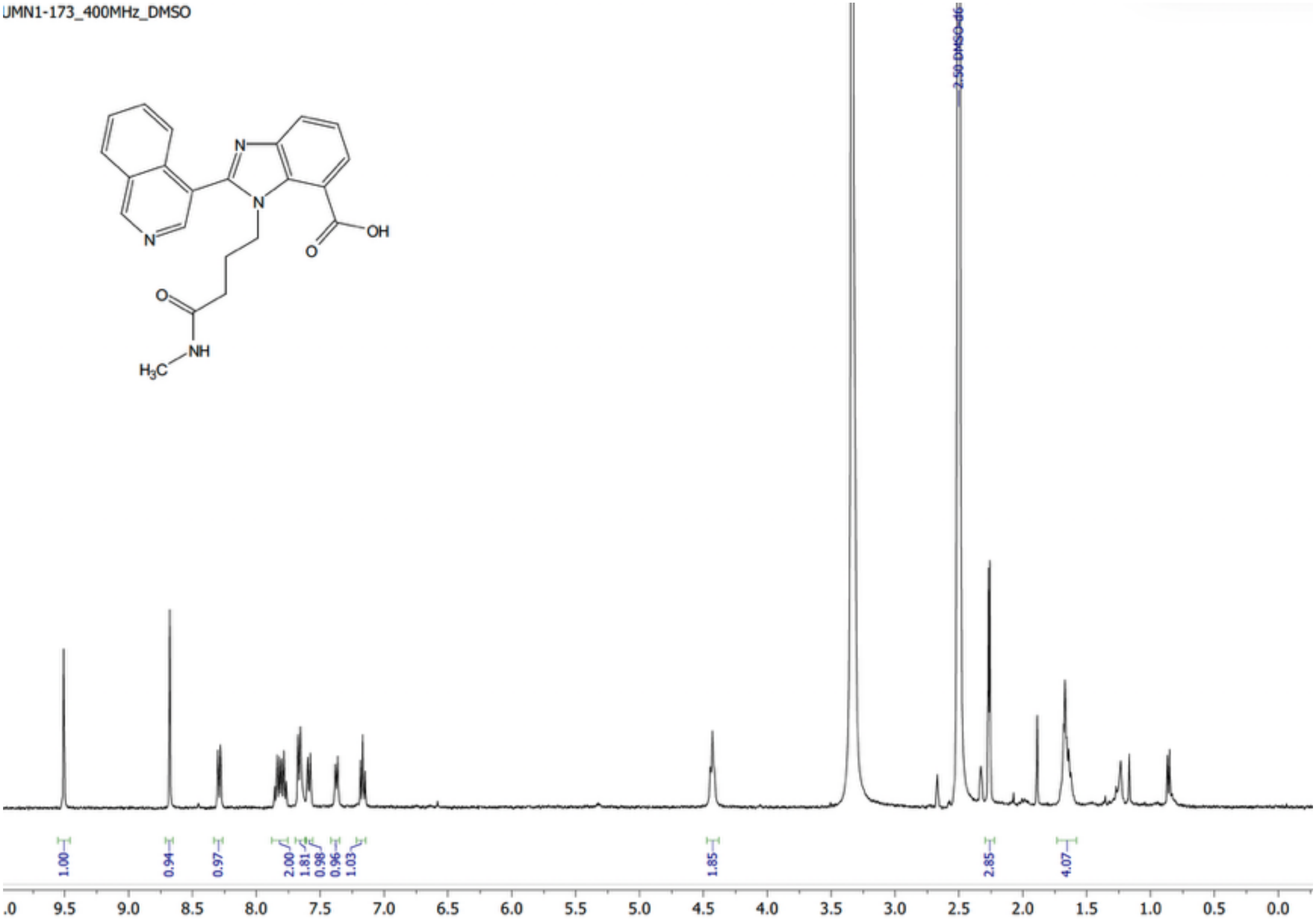

UMN1-173_400MHz_DMSO
2.50 DMSO-d6
N
N
N
O
OH
O
NH
$H_3C$
1.00
0.94
0.97
2.00
1.81
0.98
0.96
1.03
1.85
2.85
4.07
.0 9.5 9.0 8.5 8.0 7.5 7.0 6.5 6.0 5.5 5.0 4.5 4.0 3.5 3.0 2.5 2.0 1.5 1.0 0.5 0.0

SPC-UMN-165
DMSO-400MHz

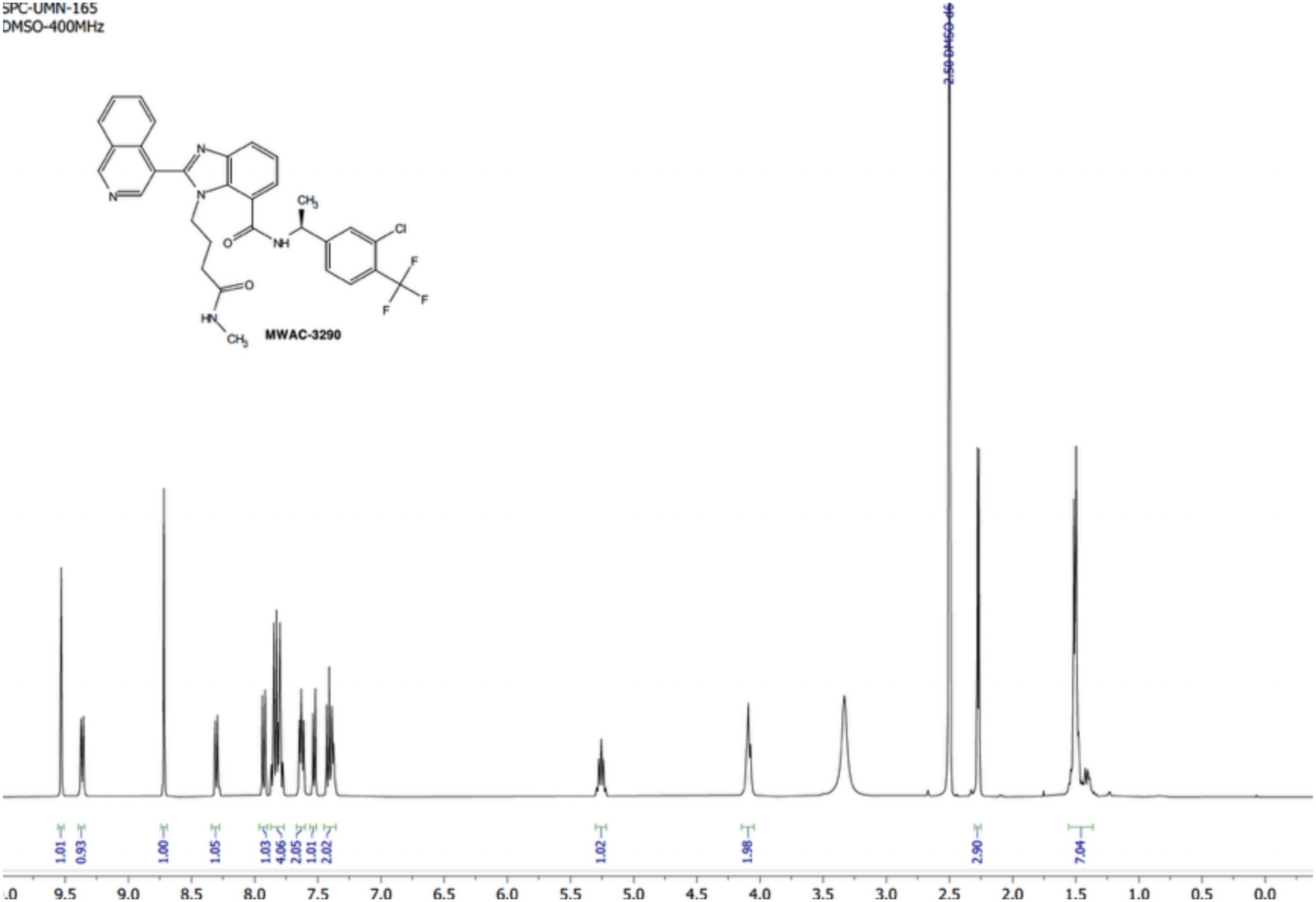

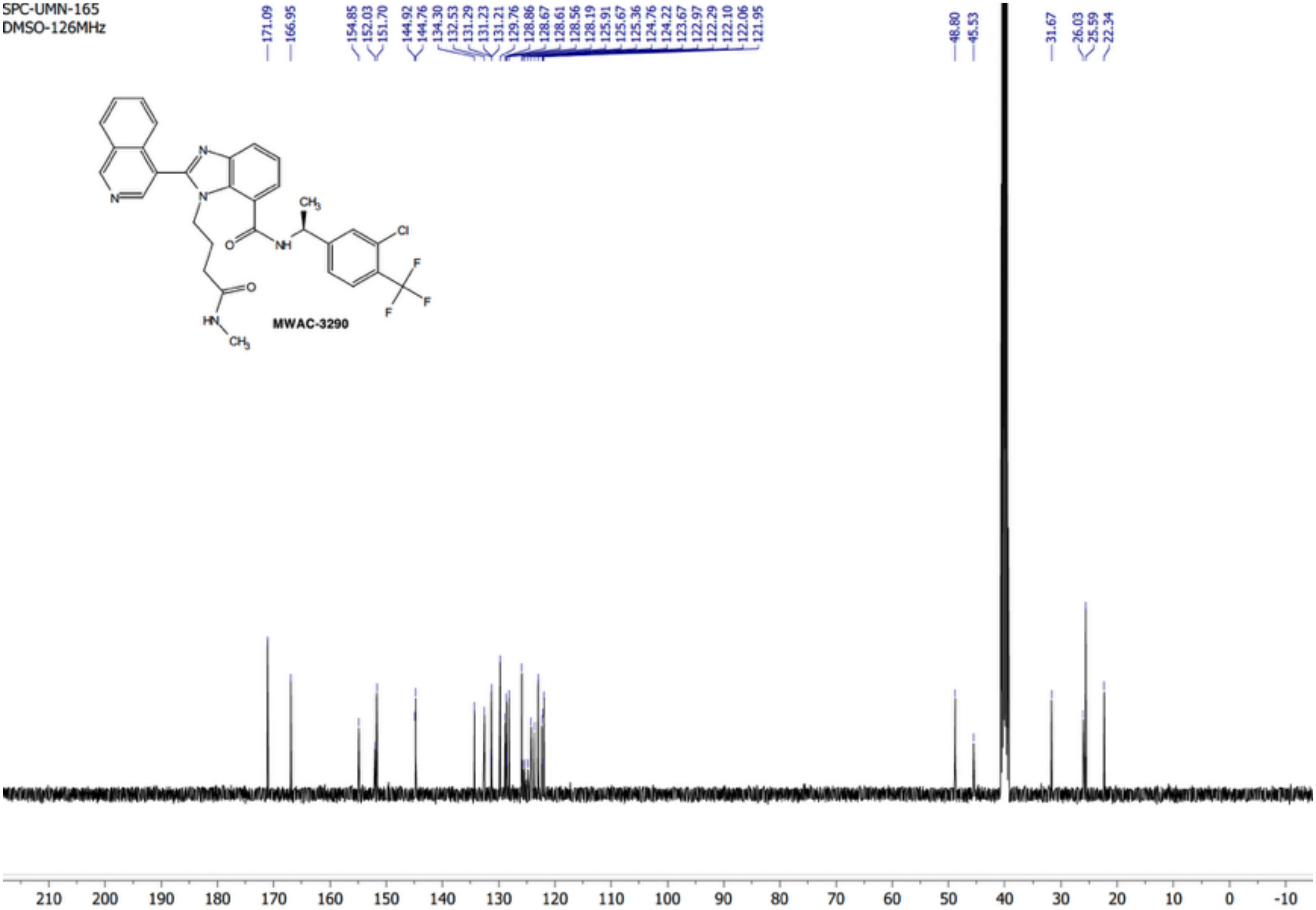

SPC-UMN-165
DMSO-126MHz
171.09
166.95
154.85
152.03
151.70
144.92
144.76
134.30
132.53
131.29
131.23
131.21
129.76
128.86
128.67
128.61
128.56
128.19
125.91
125.67
125.36
124.76
124.22
123.67
122.97
122.29
122.10
122.06
121.95
48.80
45.53
31.67
26.03
25.59
22.34
N
N
N
O
NH
$CH_3$
Cl
F
F
F
O
HN
$CH_3$
MWAC-3290
210 200 190 180 170 160 150 140 130 120 110 100 90 80 70 60 50 40 30 20 10 0 -10

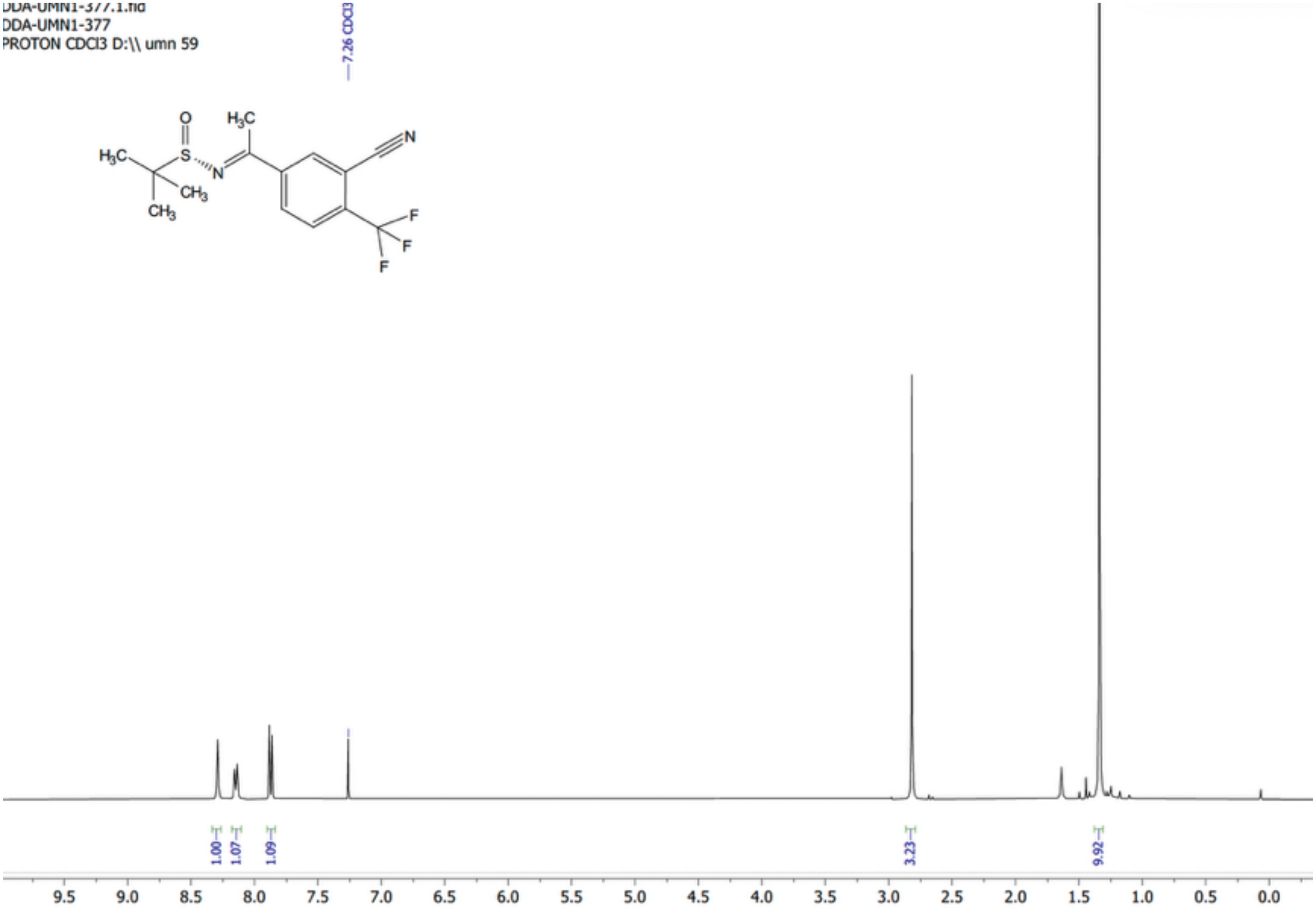

DDA-UMN1-377.1.fid
DDA-UMN1-377
PROTON CDCl3 D:\\ umn 59
7.26 CDCl3
O
$H_3C$
N
$H_3C$
S
N
$CH_3$
$CH_3$
F
F
F
1.00
1.07
1.09
3.23
9.92
9.5 9.0 8.5 8.0 7.5 7.0 6.5 6.0 5.5 5.0 4.5 4.0 3.5 3.0 2.5 2.0 1.5 1.0 0.5 0.0

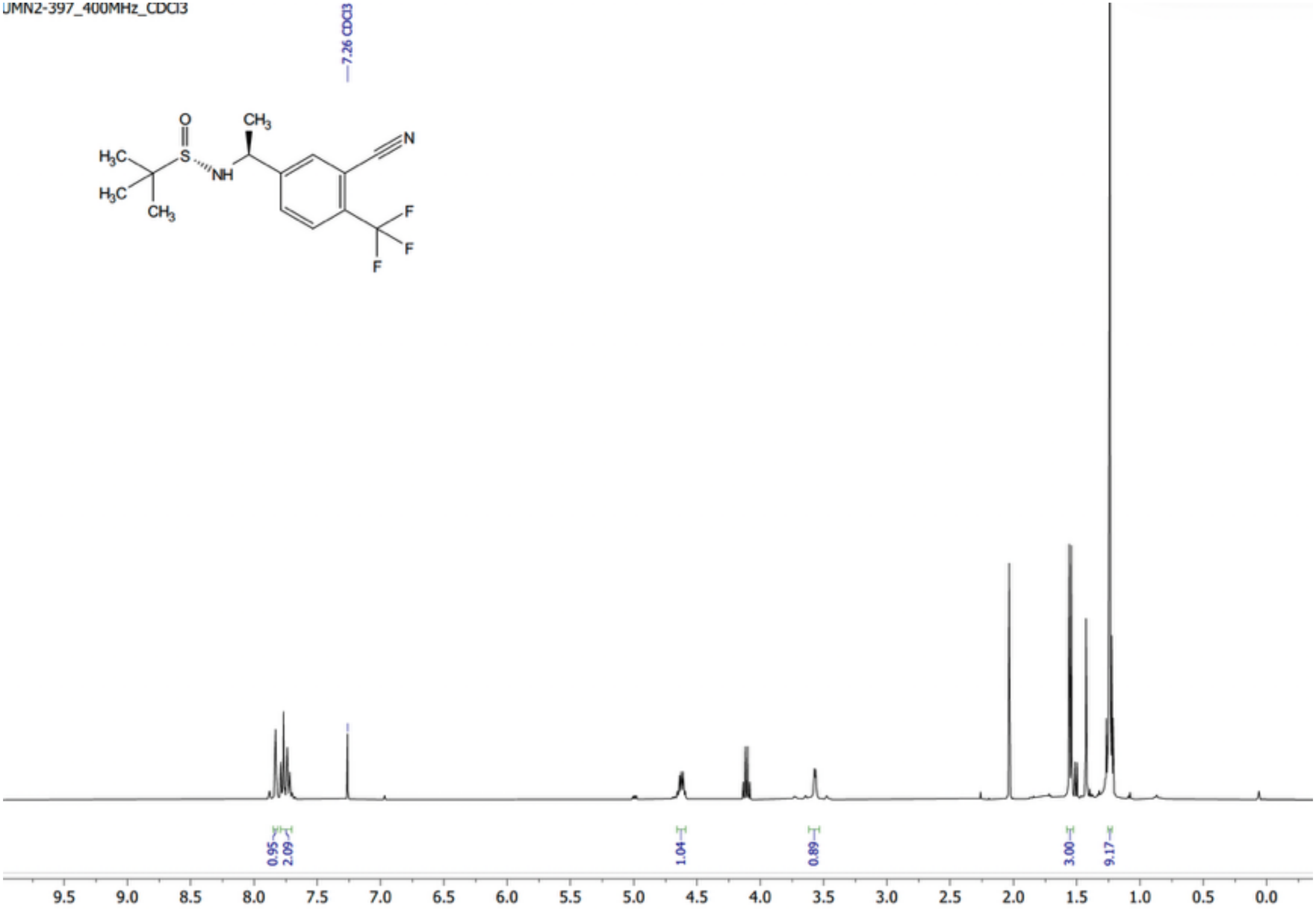

UMN2-397_400MHz_CDCl3
7.26 CDCl3
O
$CH_3$
N
$H_3C$
S
NH
$H_3C$
$CH_3$
F
F
F
0.95
2.09
1.04
0.89
3.00
9.17
9.5
9.0
8.5
8.0
7.5
7.0
6.5
6.0
5.5
5.0
4.5
4.0
3.5
3.0
2.5
2.0
1.5
1.0
0.5
0.0

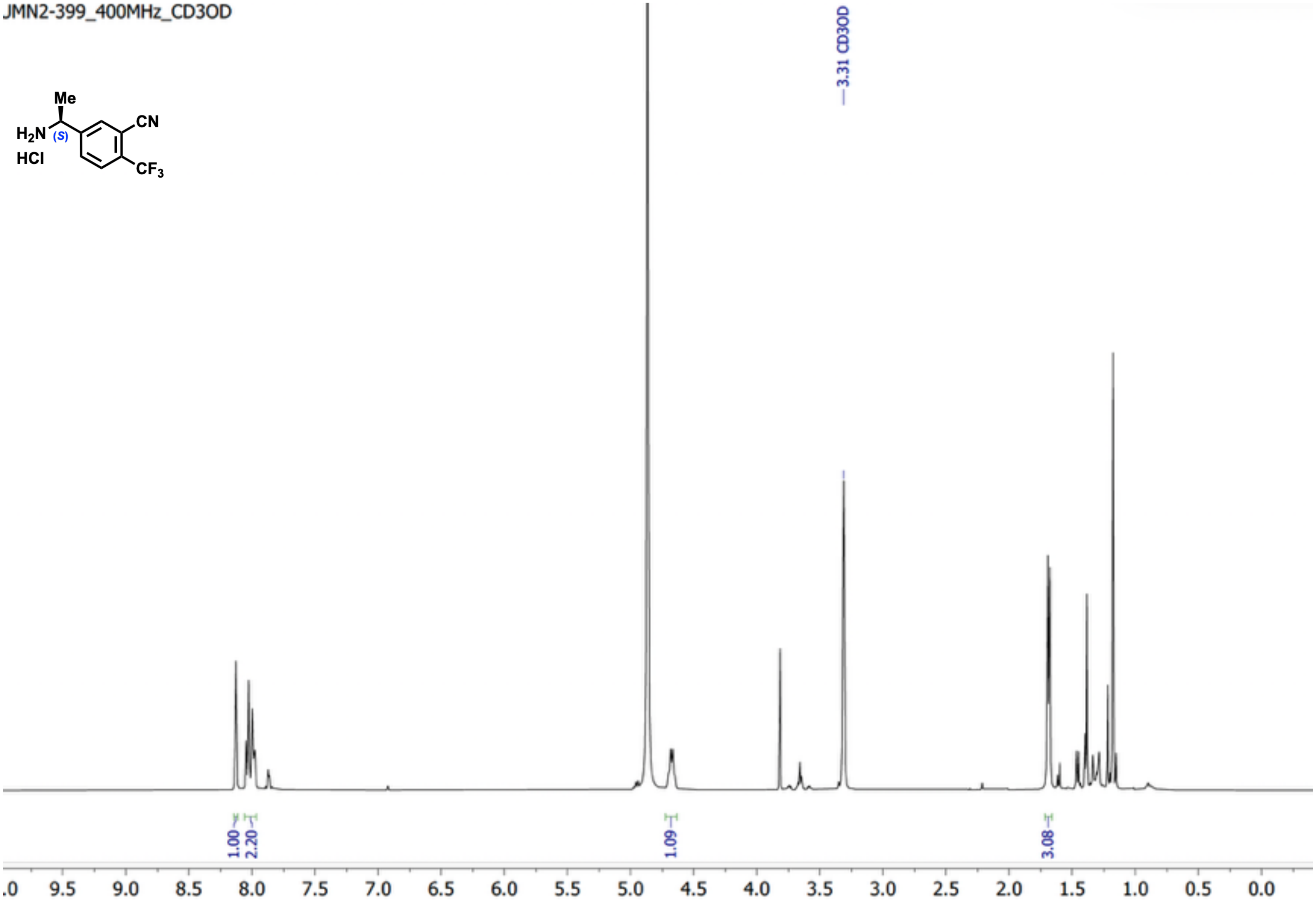

JMN2-399_400MHz_CD3OD
Me
$H_2N$
(S)
HCl
CN
$CF_3$
3.31 CD3OD
1.00
2.20
1.09
3.08
.0
9.5
9.0
8.5
8.0
7.5
7.0
6.5
6.0
5.5
5.0
4.5
4.0
3.5
3.0
2.5
2.0
1.5
1.0
0.5
0.0

SPC-UMN-166_400MHz_DMSO

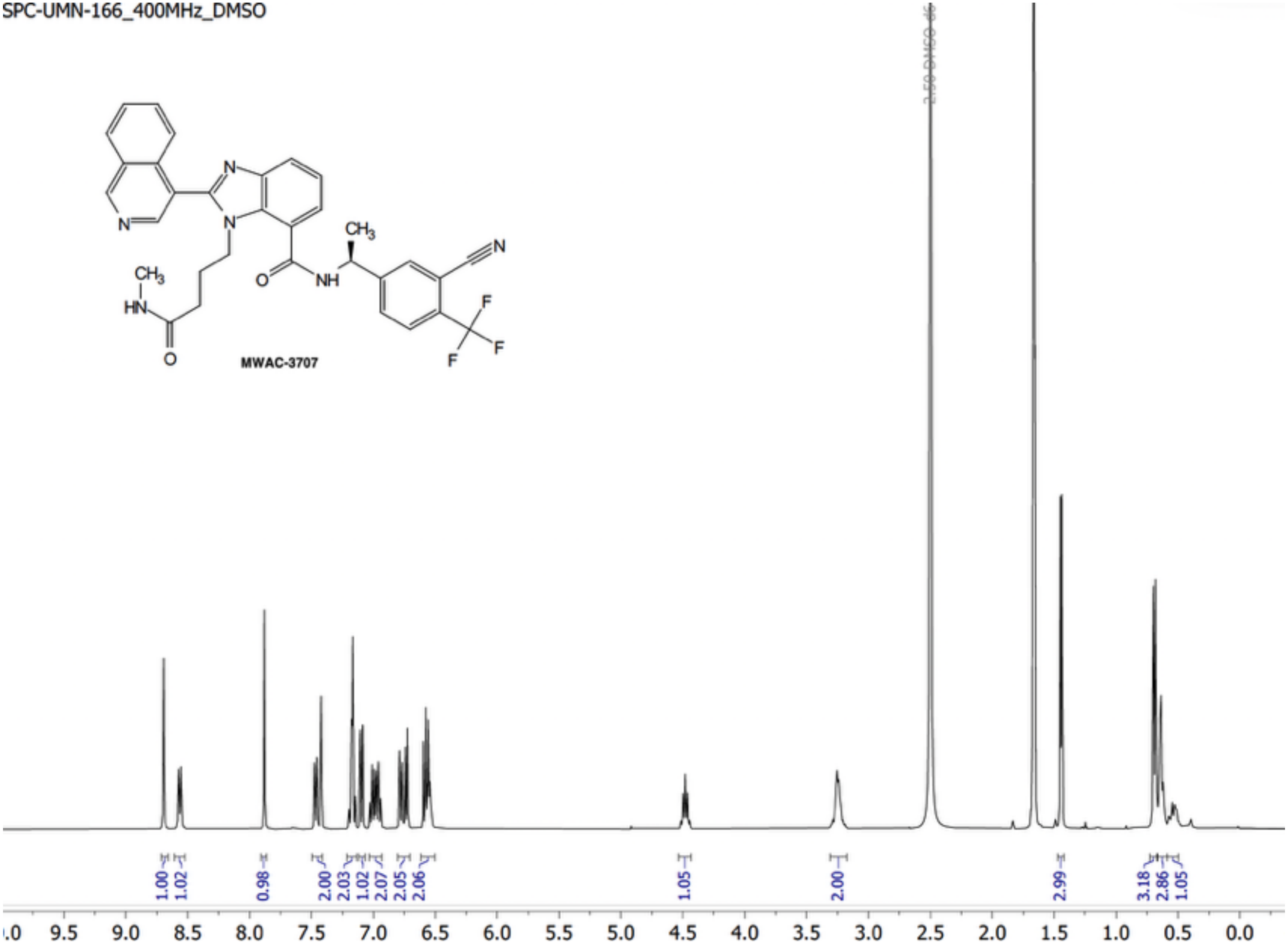

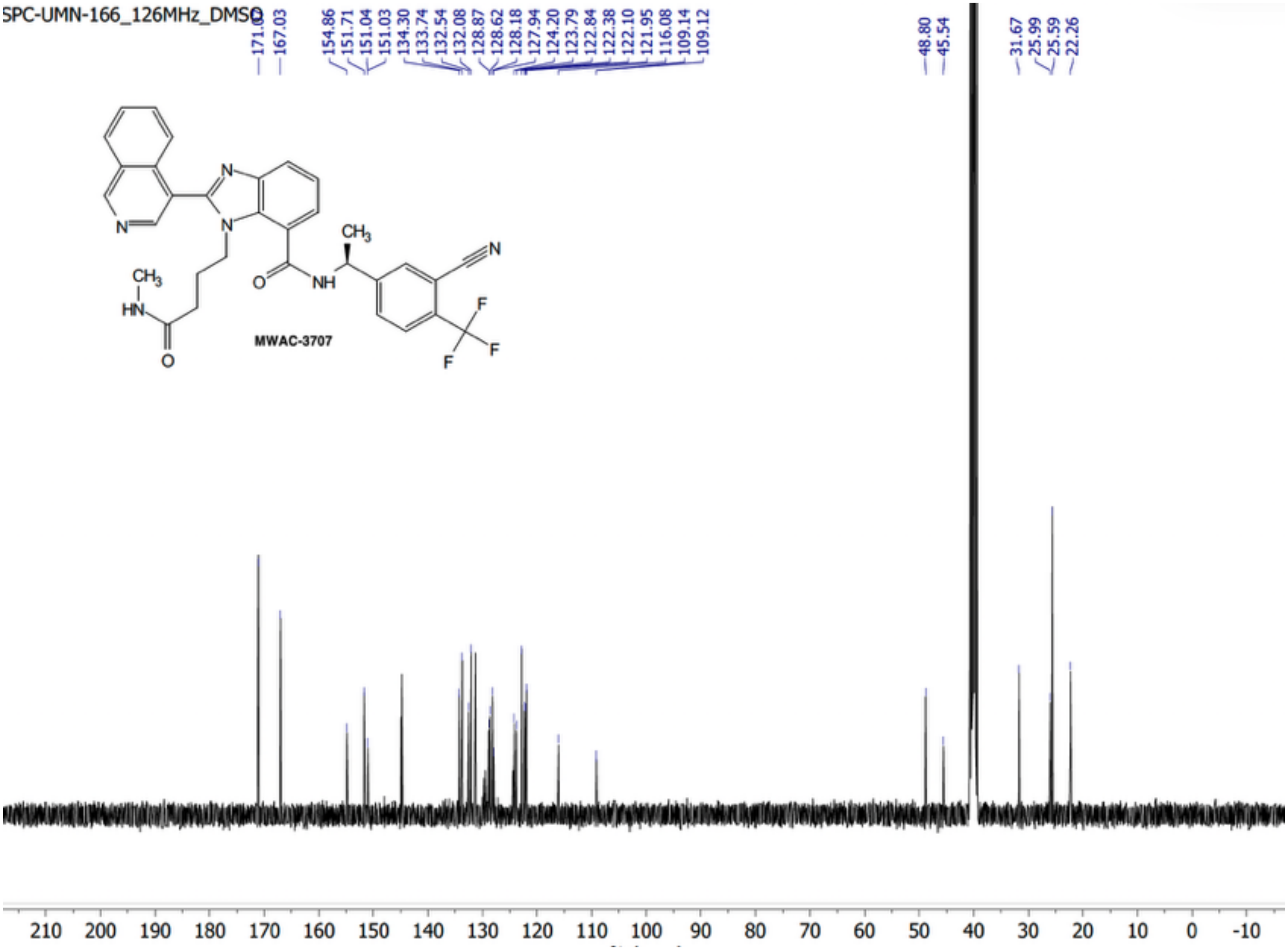

SPC-UMN-166_126MHz_DMSO
171.07
167.03
154.86
151.71
151.04
151.03
134.30
133.74
132.54
132.08
128.87
128.62
128.18
127.94
124.20
123.79
122.84
122.38
122.10
121.95
116.08
109.14
109.12
48.80
45.54
31.67
25.99
25.59
22.26
N
N
N
$CH_3$
N
O
NH
$CH_3$
HN
O
F
F
F
MWAC-3707
210 200 190 180 170 160 150 140 130 120 110 100 90 80 70 60 50 40 30 20 10 0 -10

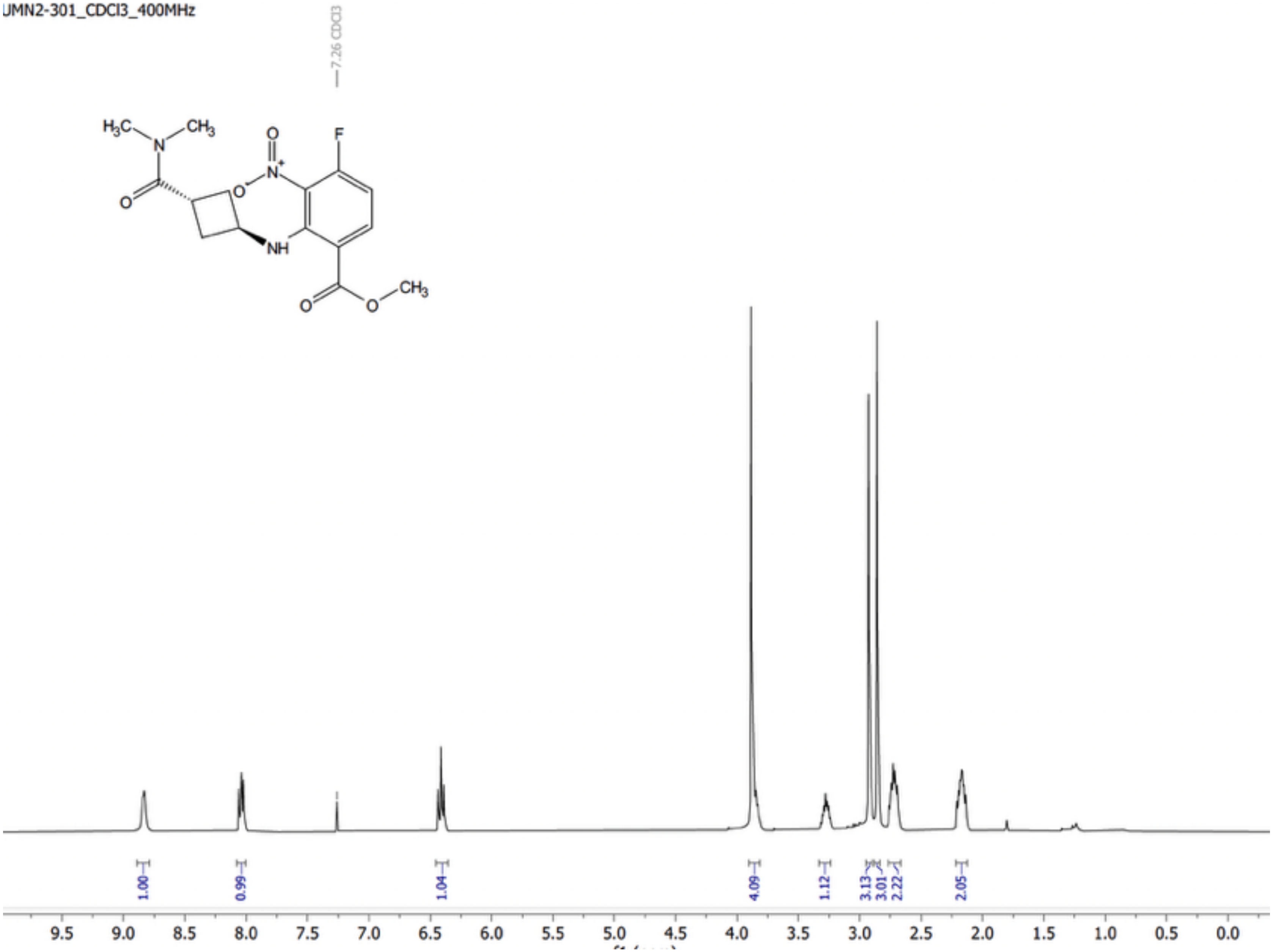

UMN2-301_CDCl3_400MHz
7.26 CDCl3
$H_3C$
$CH_3$
N
O
O
$N^+$
$O^-$
F
NH
O
O
$CH_3$
1.00
0.99
1.04
4.09
1.12
3.13
3.01
2.22
2.05
9.5 9.0 8.5 8.0 7.5 7.0 6.5 6.0 5.5 5.0 4.5 4.0 3.5 3.0 2.5 2.0 1.5 1.0 0.5 0.0

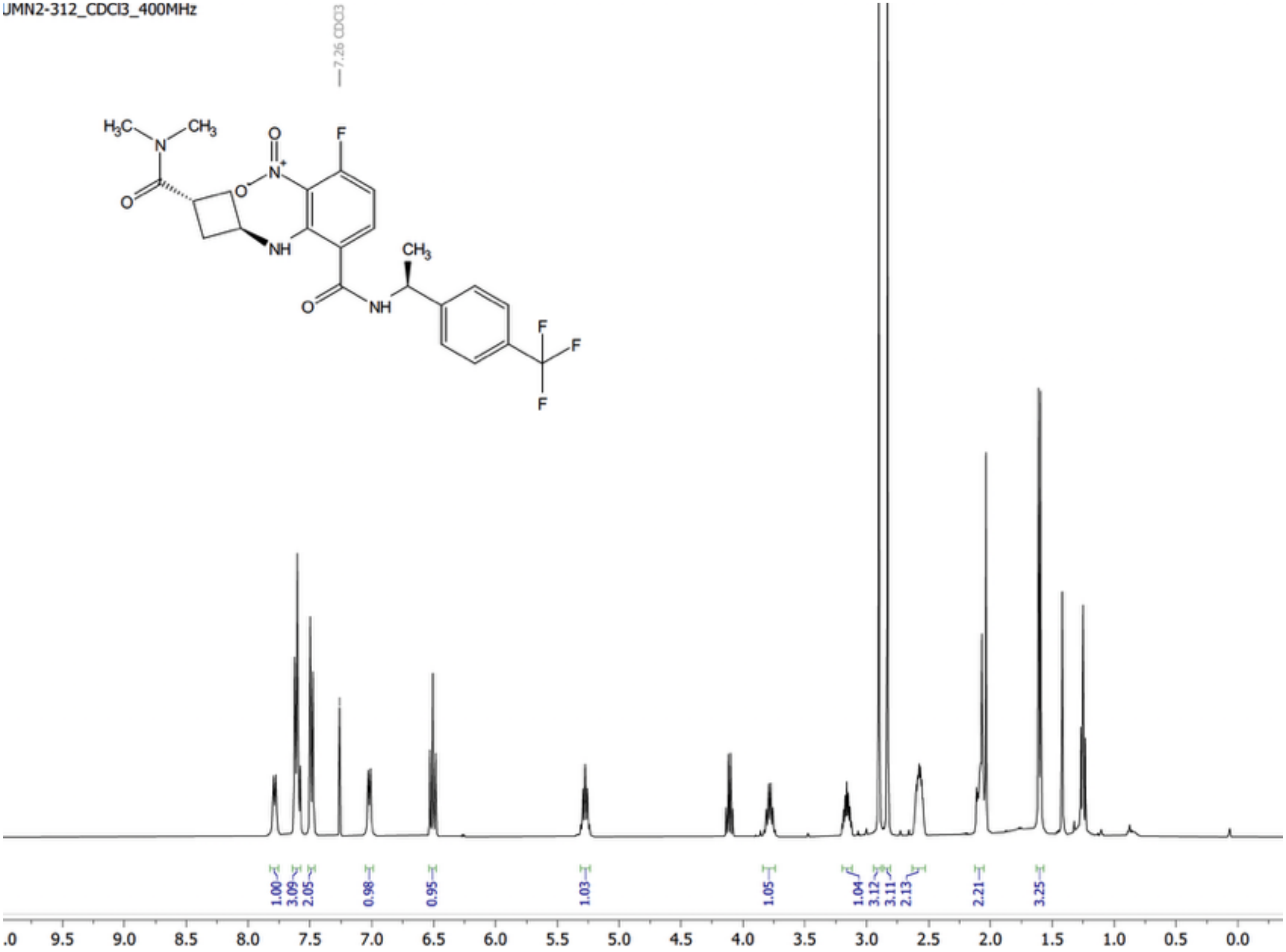

UMN2-312_CDCl3_400MHz
7.26 CDCl3
$H_3C$
$CH_3$
N
O
O
$N^+$
$O^-$
F
NH
$CH_3$
O
NH
F
F
F
1.00
3.09
2.05
0.98
0.95
1.03
1.05
1.04
3.12
3.11
2.13
2.21
3.25
.0 9.5 9.0 8.5 8.0 7.5 7.0 6.5 6.0 5.5 5.0 4.5 4.0 3.5 3.0 2.5 2.0 1.5 1.0 0.5 0.0

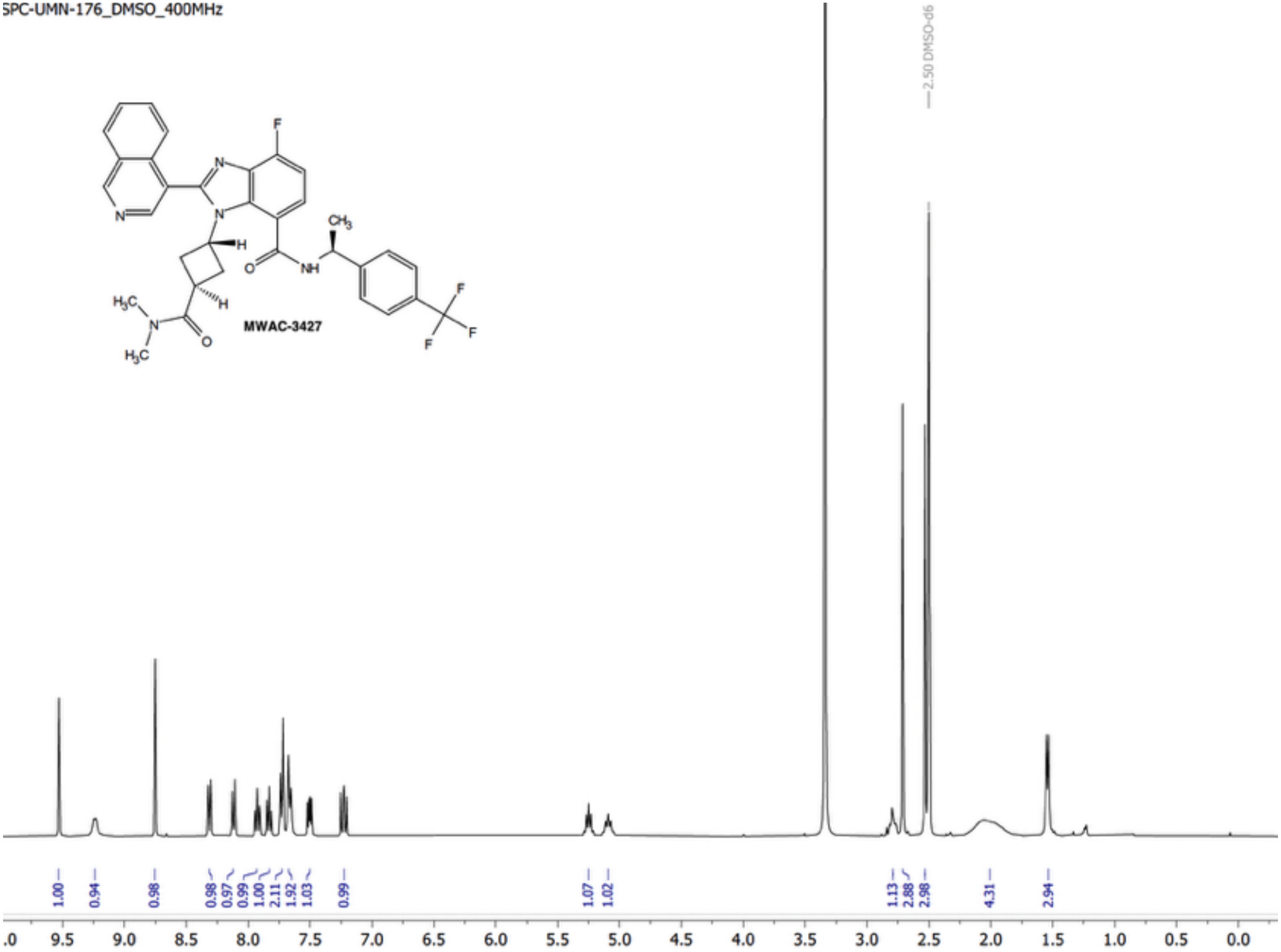

SPC-UMN-176_DMSO_400MHz
F
N
N
N
H
$CH_3$
O
NH
H
F
F
F
$H_3C$
N
O
$H_3C$
MWAC-3427
2.50 DMSO-d6
1.00
0.94
0.98
0.98
0.97
0.99
1.00
2.11
1.92
1.03
0.99
1.07
1.02
1.13
2.88
2.98
4.31
2.94
.0 9.5 9.0 8.5 8.0 7.5 7.0 6.5 6.0 5.5 5.0 4.5 4.0 3.5 3.0 2.5 2.0 1.5 1.0 0.5 0.0

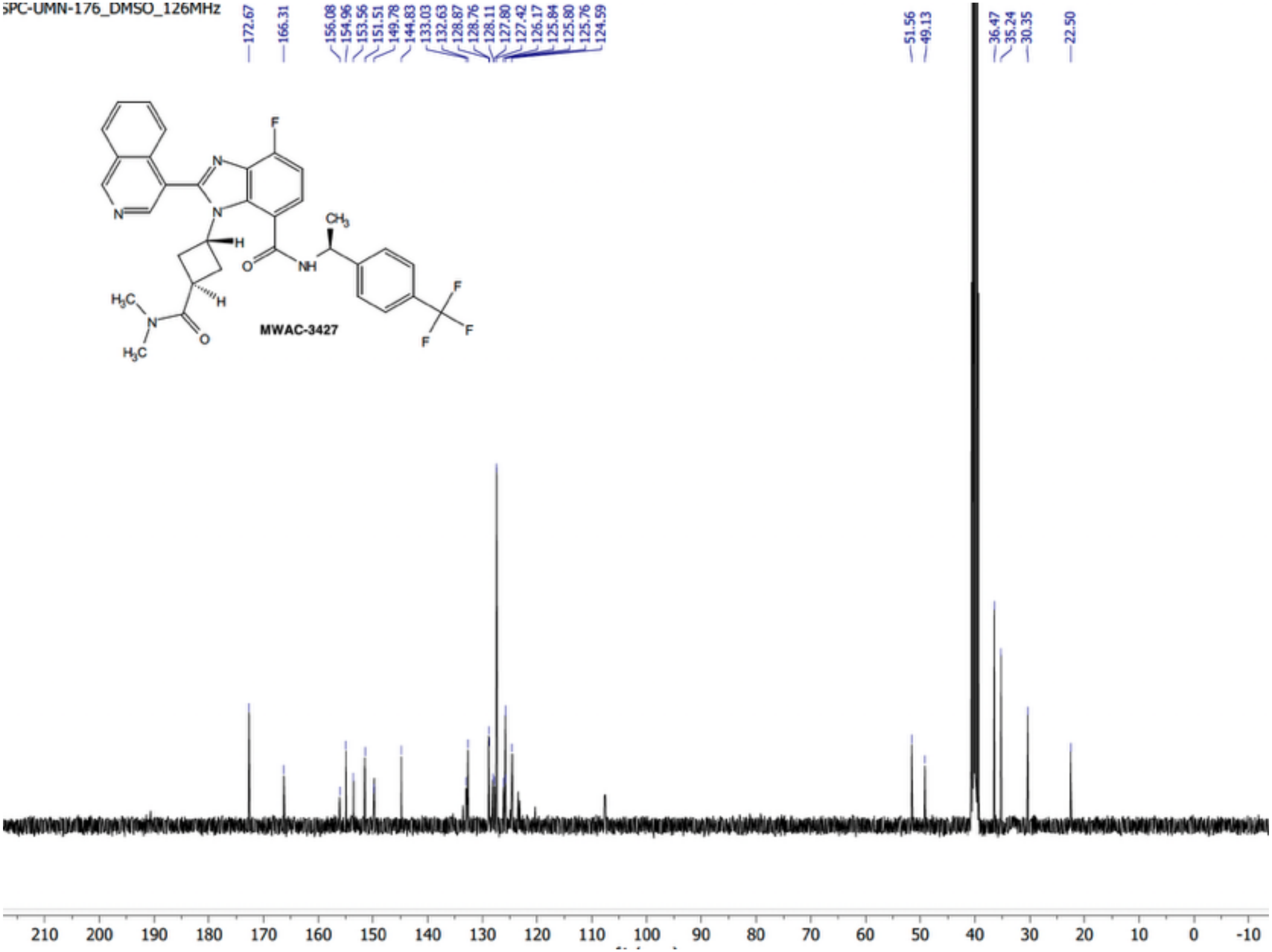

SPC-UMN-176_DMSO_126MHz
172.67
166.31
156.08
154.96
153.56
151.51
149.78
144.83
133.03
132.63
128.87
128.76
128.11
127.80
127.42
126.17
125.84
125.80
125.76
124.59
51.56
49.13
36.47
35.24
30.35
22.50
F
N
N
N
H
H
O
NH
$CH_3$
F
F
F
$H_3C$
N
$H_3C$
O
MWAC-3427
210 200 190 180 170 160 150 140 130 120 110 100 90 80 70 60 50 40 30 20 10 0 -10

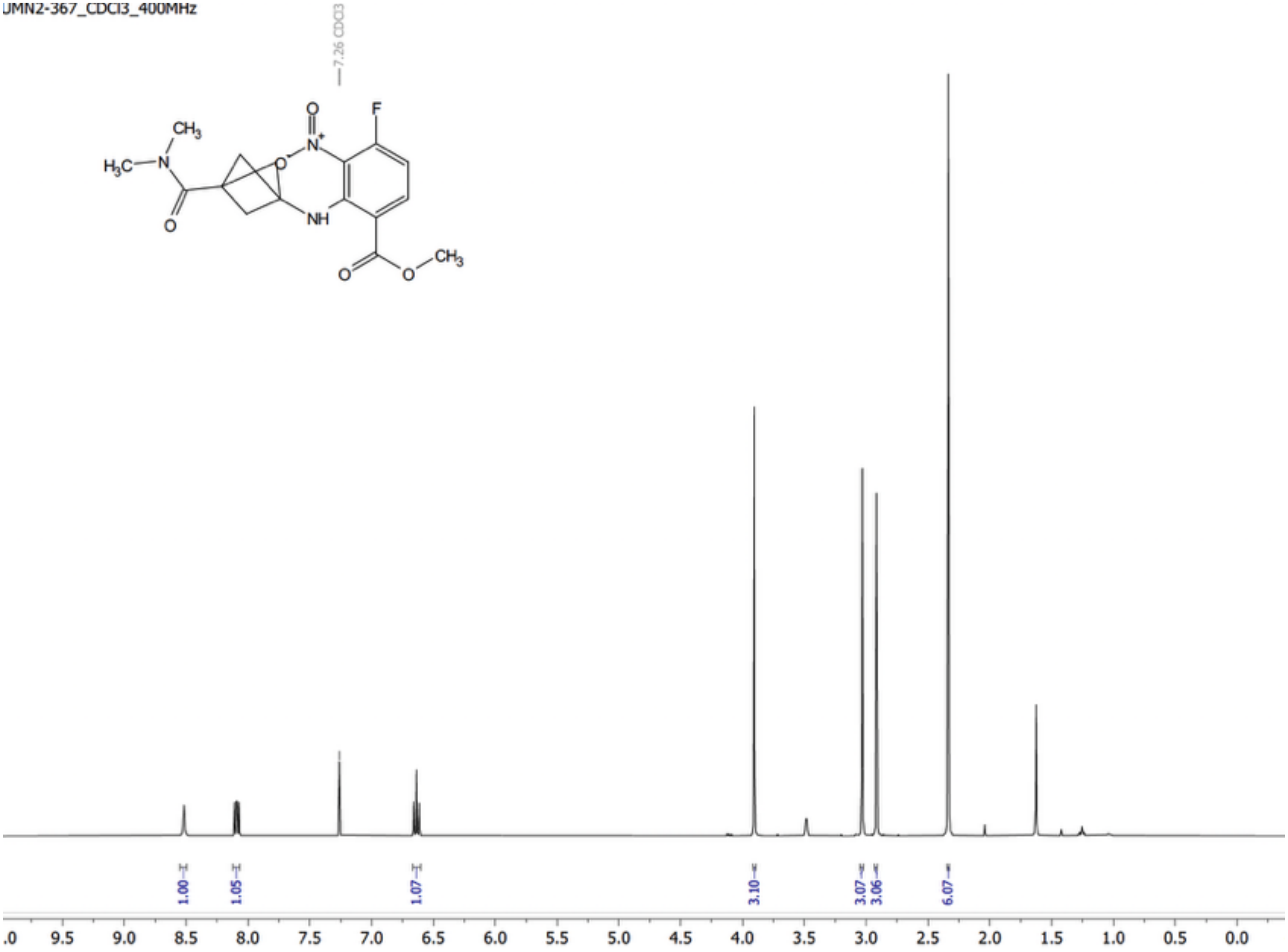

UMN2-367_CDCl3_400MHz
7.26 CDCl3
$CH_3$
$H_3C$
N
O
$N^+$
$O^-$
O
F
NH
O
O
$CH_3$
1.00
1.05
1.07
3.10
3.07
3.06
6.07
.0 9.5 9.0 8.5 8.0 7.5 7.0 6.5 6.0 5.5 5.0 4.5 4.0 3.5 3.0 2.5 2.0 1.5 1.0 0.5 0.0

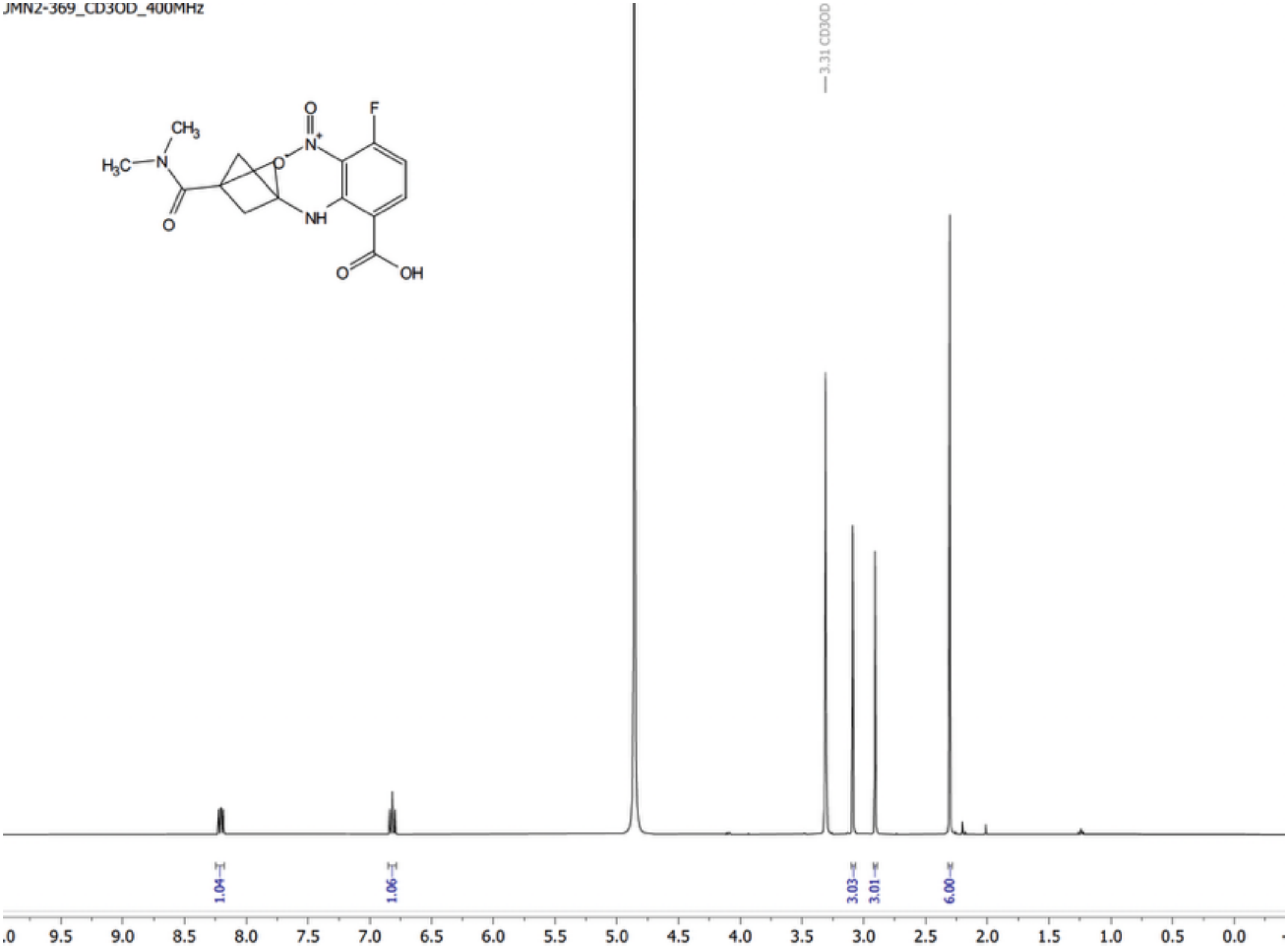

JMN2-369_CD3OD_400MHz
3.31 CD3OD
$H_3C$
$CH_3$
N
O
O
$N^+$
$O^-$
F
NH
O
OH
1.04
1.06
3.03
3.01
6.00
.0 9.5 9.0 8.5 8.0 7.5 7.0 6.5 6.0 5.5 5.0 4.5 4.0 3.5 3.0 2.5 2.0 1.5 1.0 0.5 0.0

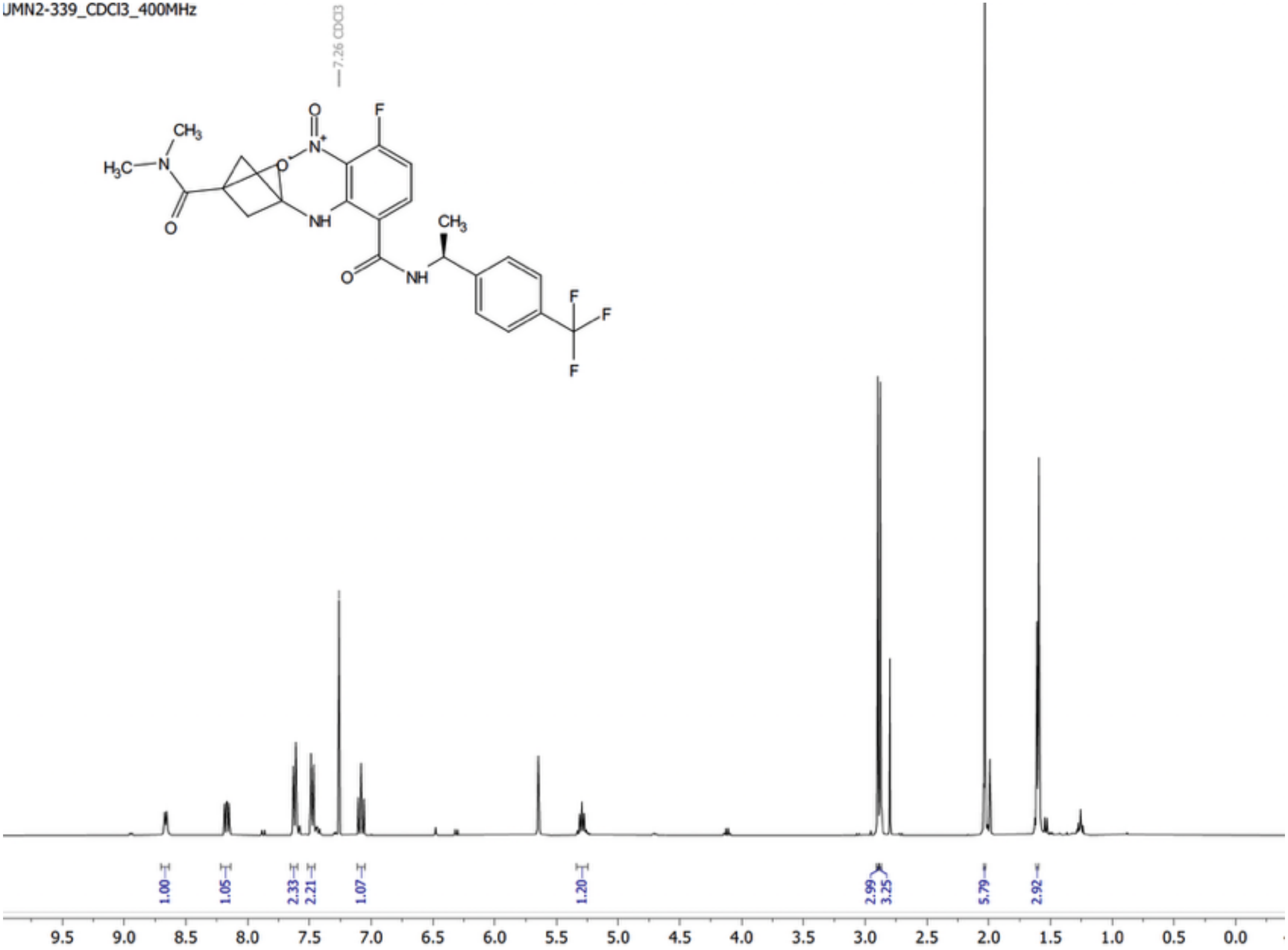

JMN2-339_CDCl3_400MHz
7.26 CDCl3
$CH_3$
$H_3C$
N
O
O
$N^+$
$O^-$
F
NH
$CH_3$
O
NH
F
F
F
1.00
1.05
2.33
2.21
1.07
1.20
2.99
3.25
5.79
2.92
9.5 9.0 8.5 8.0 7.5 7.0 6.5 6.0 5.5 5.0 4.5 4.0 3.5 3.0 2.5 2.0 1.5 1.0 0.5 0.0

SPC-UMN-173_400MHz_DMSO

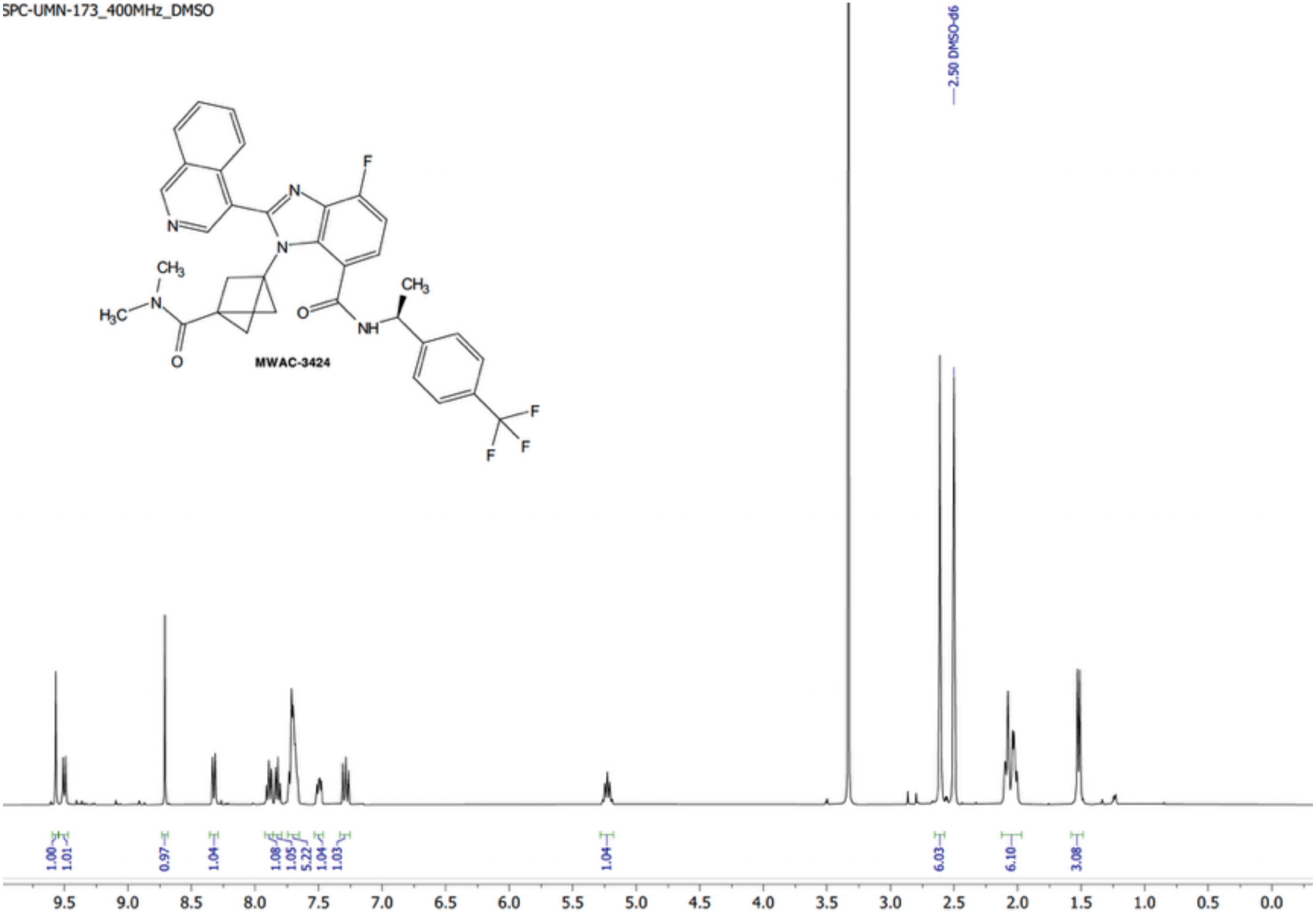

SPC-UMN-173_126MHz_DMSO

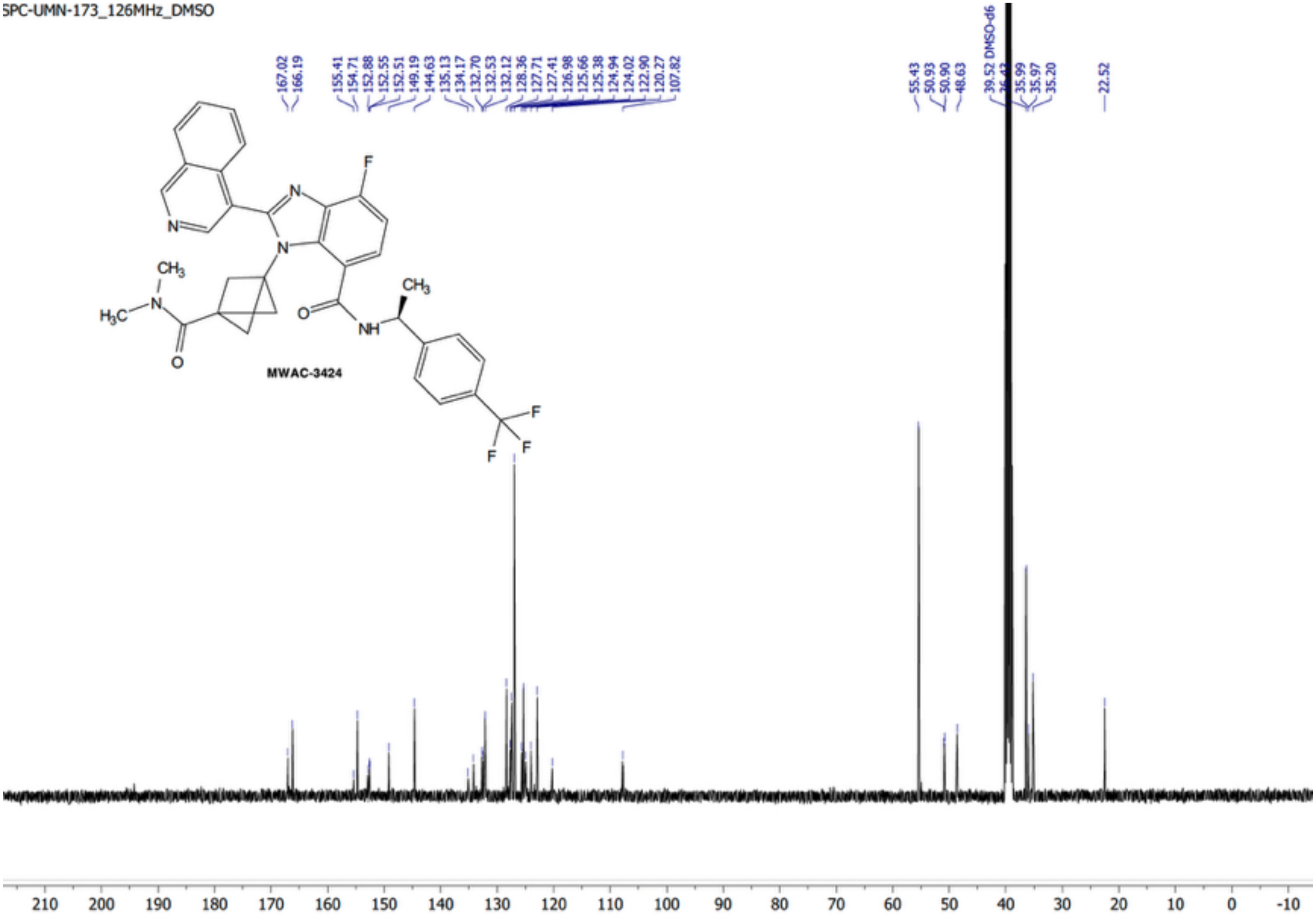

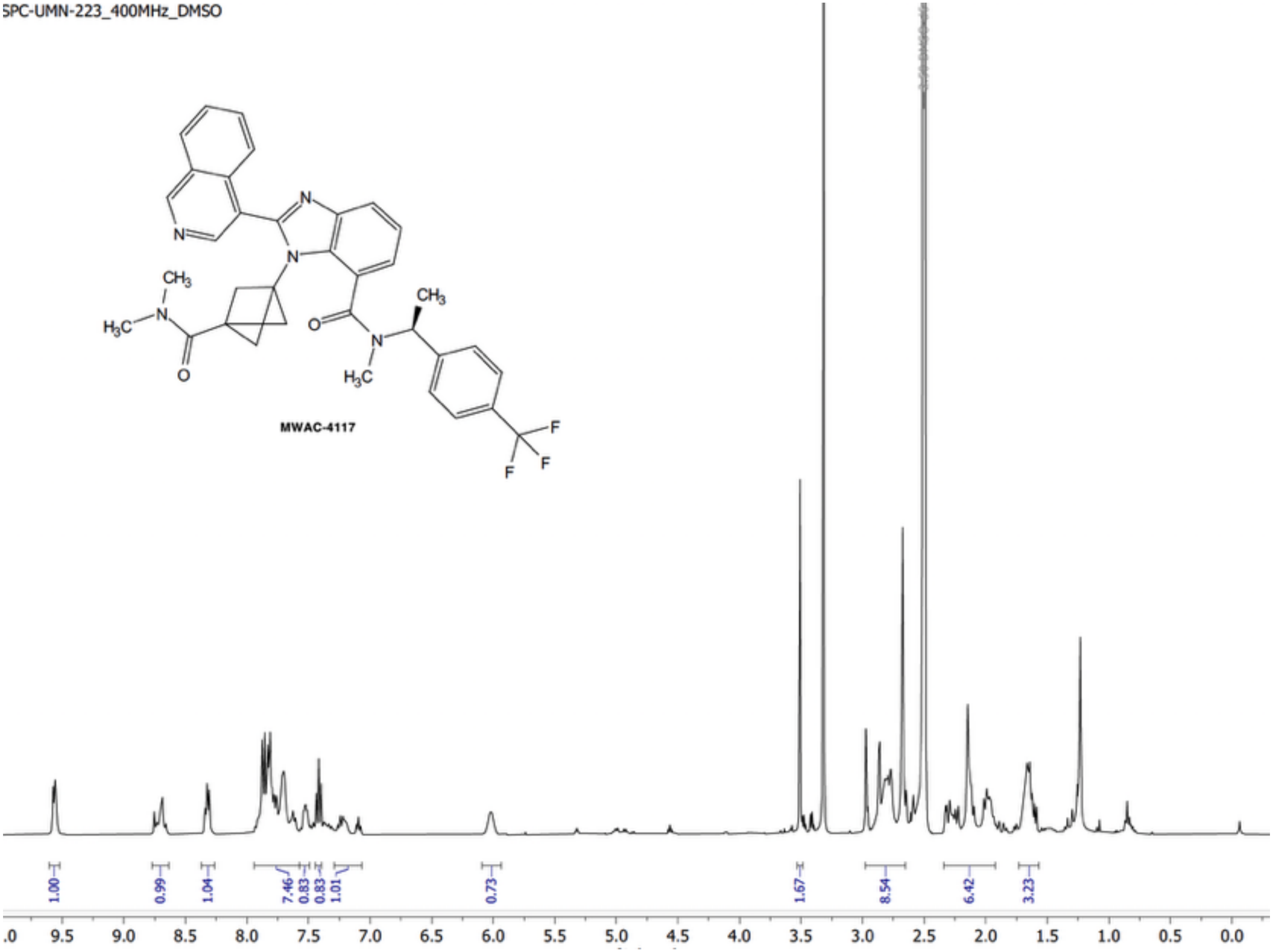

SPC-UMN-223_400MHz_DMSO
N
N
N
$CH_3$
$H_3C$
N
O
O
$CH_3$
N
$H_3C$
F
F
F
MWAC-4117
1.00
0.99
1.04
7.46
0.83
0.83
1.01
0.73
1.67
8.54
6.42
3.23
.0 9.5 9.0 8.5 8.0 7.5 7.0 6.5 6.0 5.5 5.0 4.5 4.0 3.5 3.0 2.5 2.0 1.5 1.0 0.5 0.0

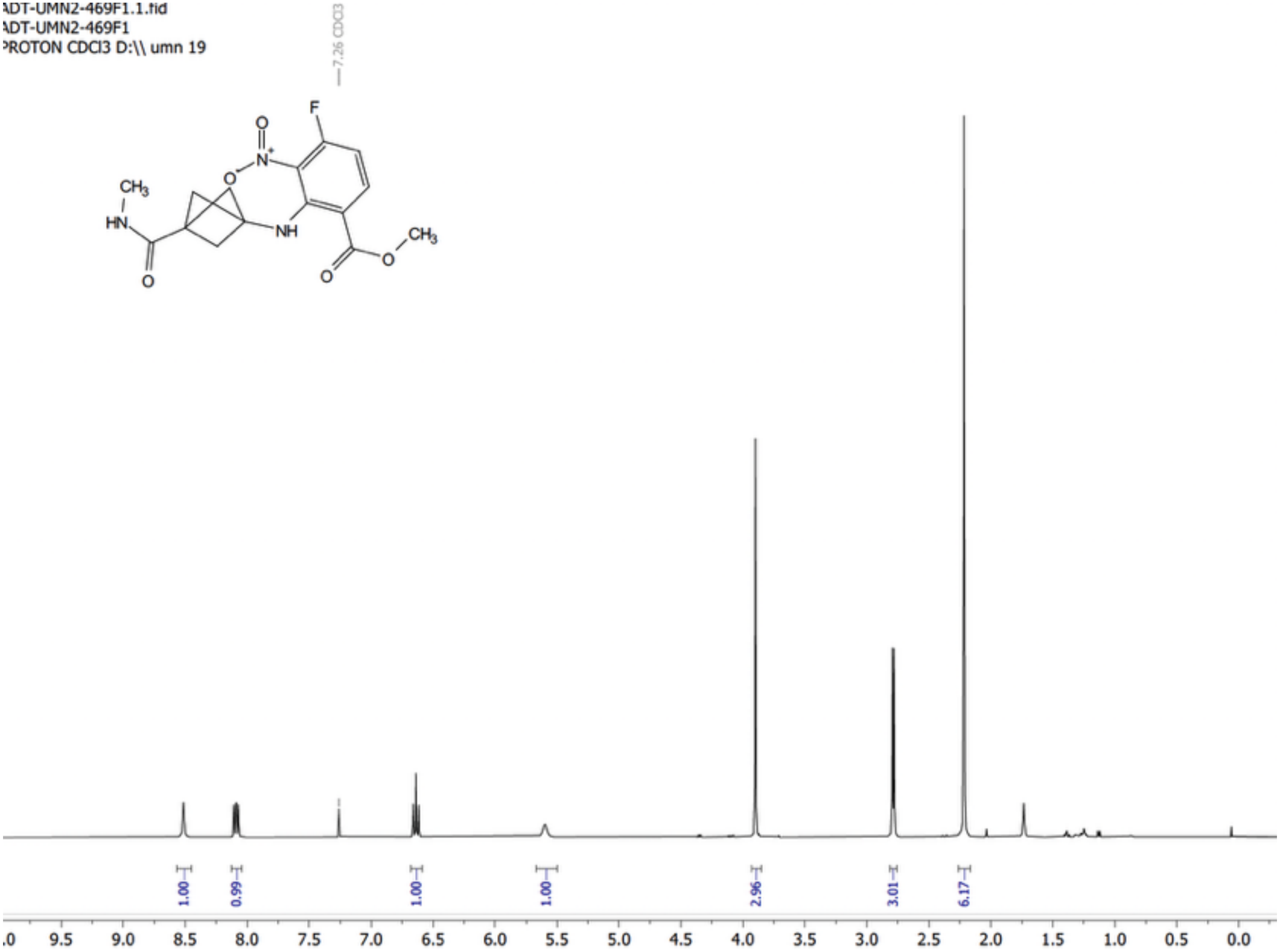


ADT-UMN2-469F1.1.fid
ADT-UMN2-469F1
PROTON CDCl3 D:\\ umn 19
7.26 CDCl3
F
O
N+
O-
$CH_3$
HN
O
NH
O
O
$CH_3$
1.00
0.99
1.00
1.00
2.96
3.01
6.17
.0 9.5 9.0 8.5 8.0 7.5 7.0 6.5 6.0 5.5 5.0 4.5 4.0 3.5 3.0 2.5 2.0 1.5 1.0 0.5 0.0

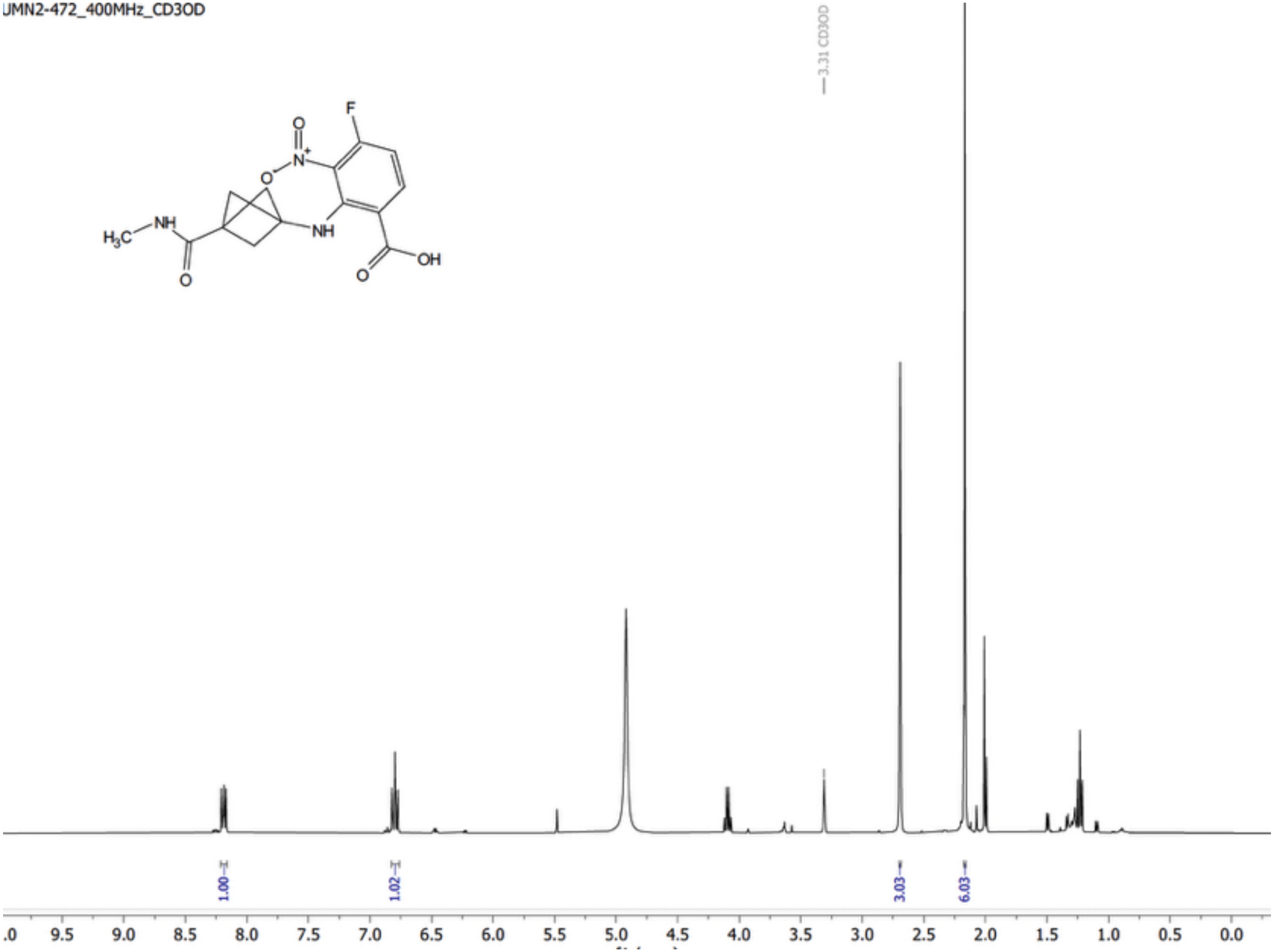

UMN2-472_400MHz_CD3OD
3.31 CD3OD
F
O
N+
O-
NH
H3C
NH
O
O
OH
1.00
1.02
3.03
6.03
.0 9.5 9.0 8.5 8.0 7.5 7.0 6.5 6.0 5.5 5.0 4.5 4.0 3.5 3.0 2.5 2.0 1.5 1.0 0.5 0.0

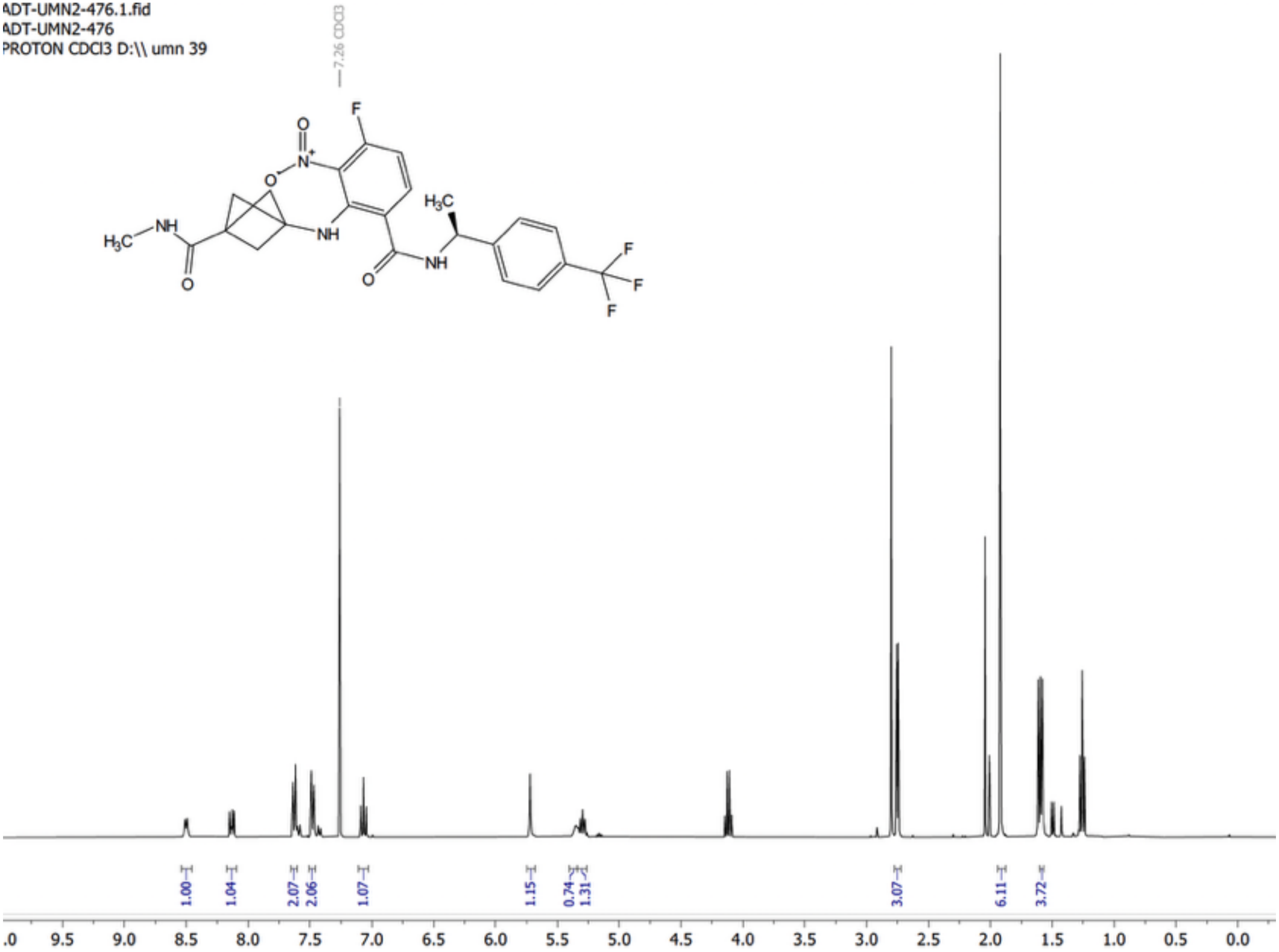

ADT-UMN2-476.1.fid
ADT-UMN2-476
PROTON CDCl3 D:\\ umn 39
7.26 CDCl3
F
O
$N^+$
$O^-$
$H_3C$
NH
O
NH
$H_3C$
O
NH
F
F
F
1.00
1.04
2.07
2.06
1.07
1.15
0.74
1.31
3.07
6.11
3.72
.0 9.5 9.0 8.5 8.0 7.5 7.0 6.5 6.0 5.5 5.0 4.5 4.0 3.5 3.0 2.5 2.0 1.5 1.0 0.5 0.0

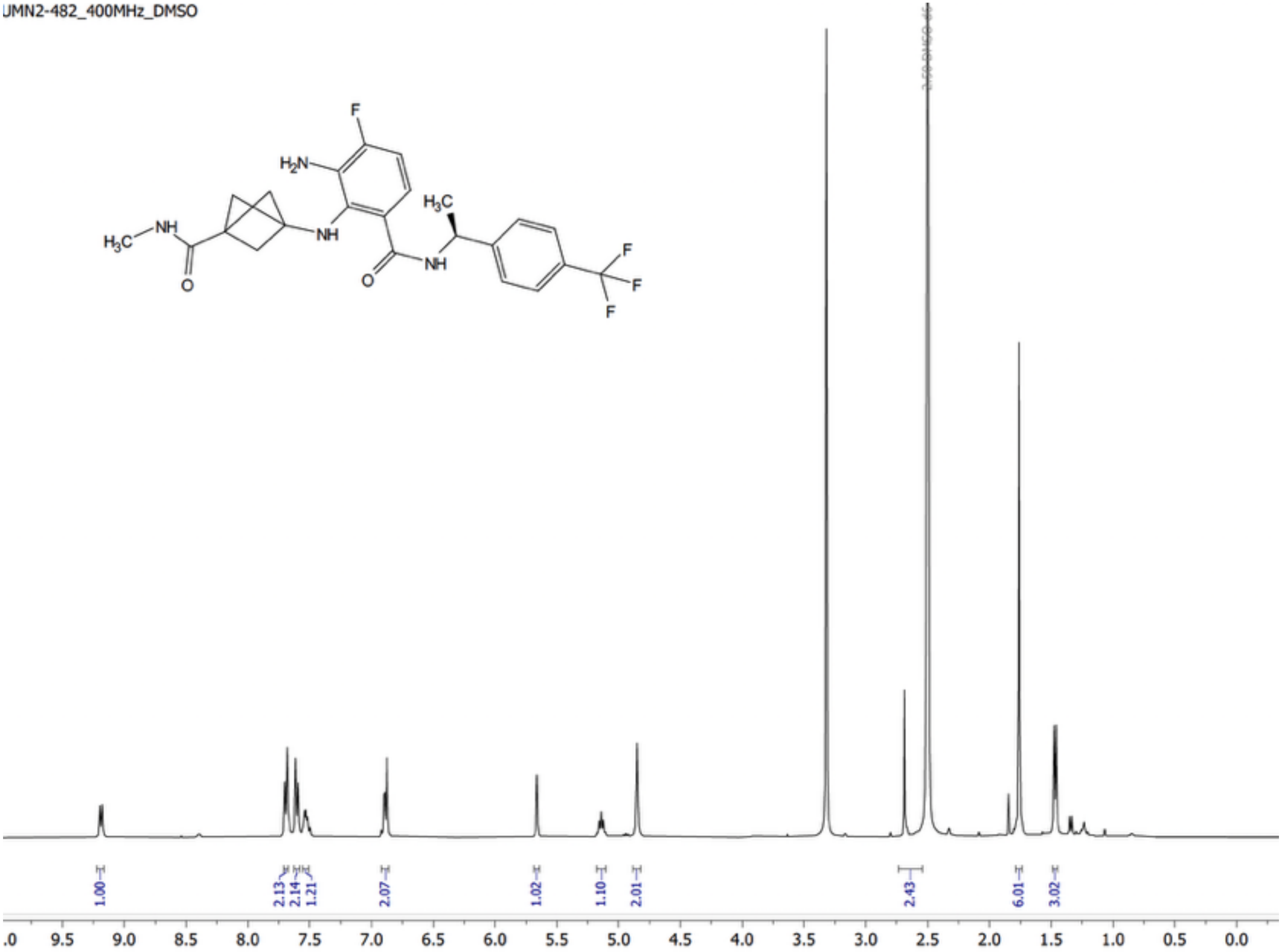

UMN2-482_400MHz_DMSO
2.50 DMSO-d6
F
$H_2N$
$H_3C$
NH
O
NH
$H_3C$
O
NH
F
F
F
1.00
2.13
2.14
1.21
2.07
1.02
1.10
2.01
2.43
6.01
3.02
.0 9.5 9.0 8.5 8.0 7.5 7.0 6.5 6.0 5.5 5.0 4.5 4.0 3.5 3.0 2.5 2.0 1.5 1.0 0.5 0.0

SPC-UMN-207_400MHz_DMSO

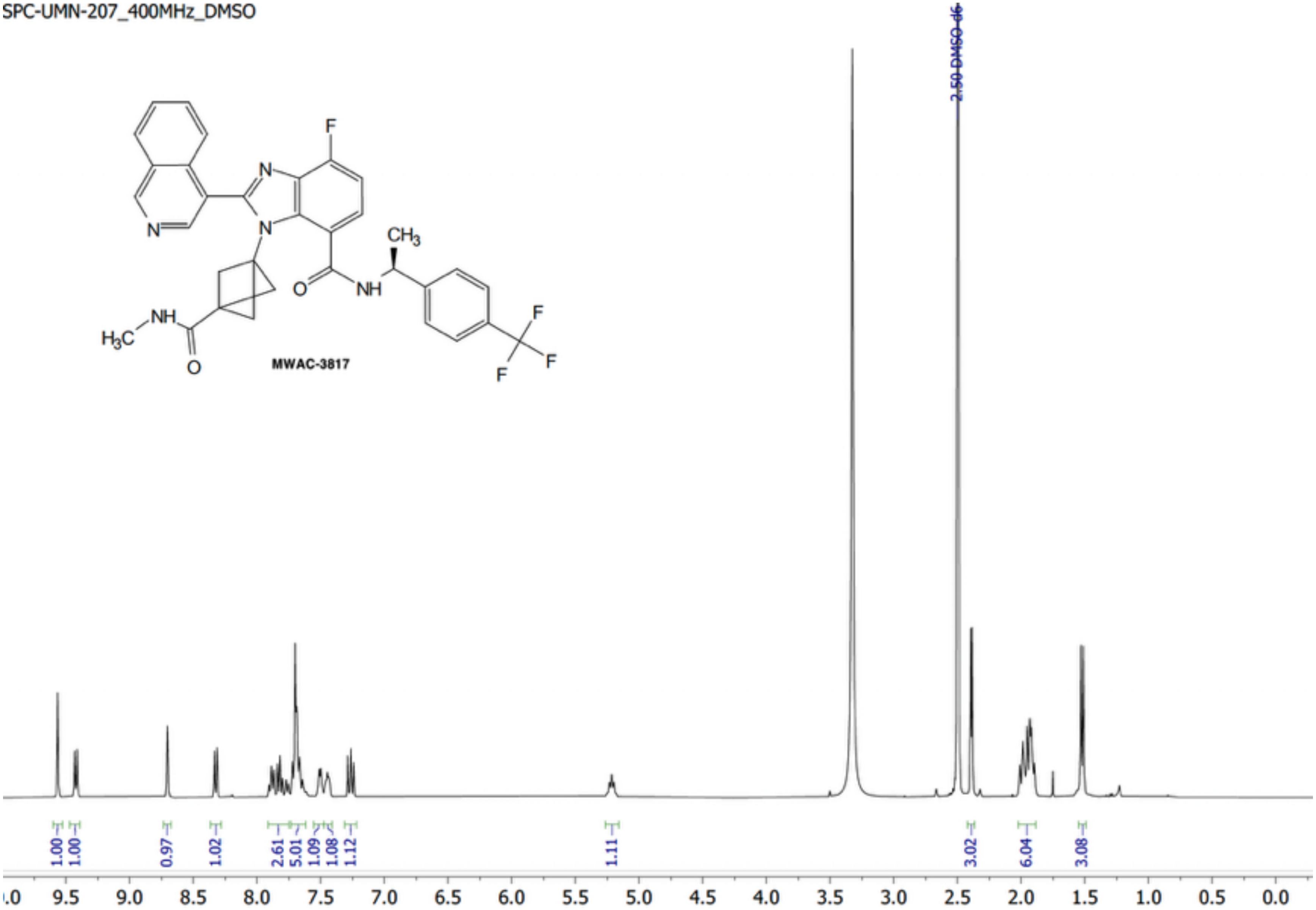

SPC-UMN-207_126MHz_DMSO

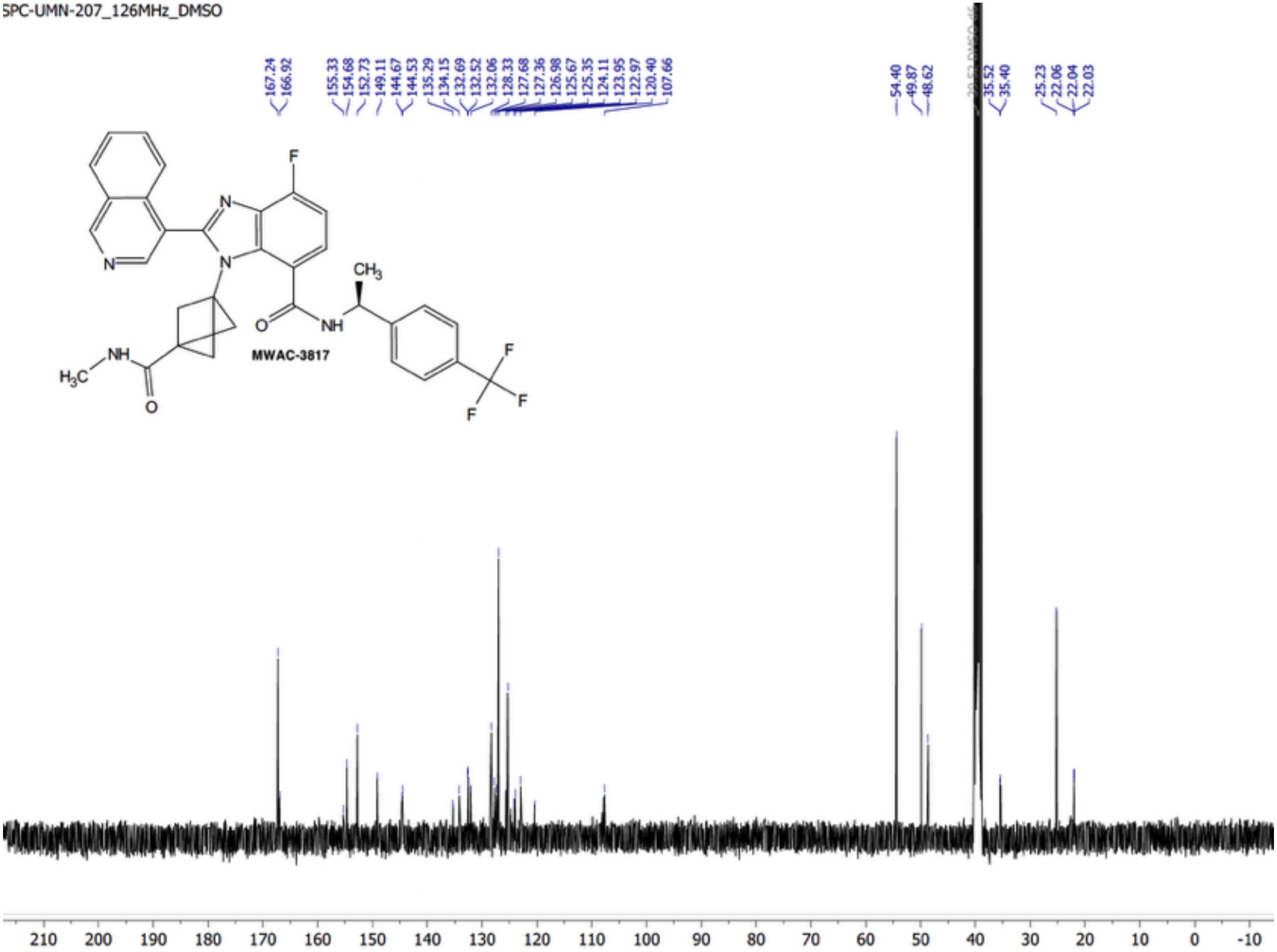

UMN2-311_400MHz_CDCl3

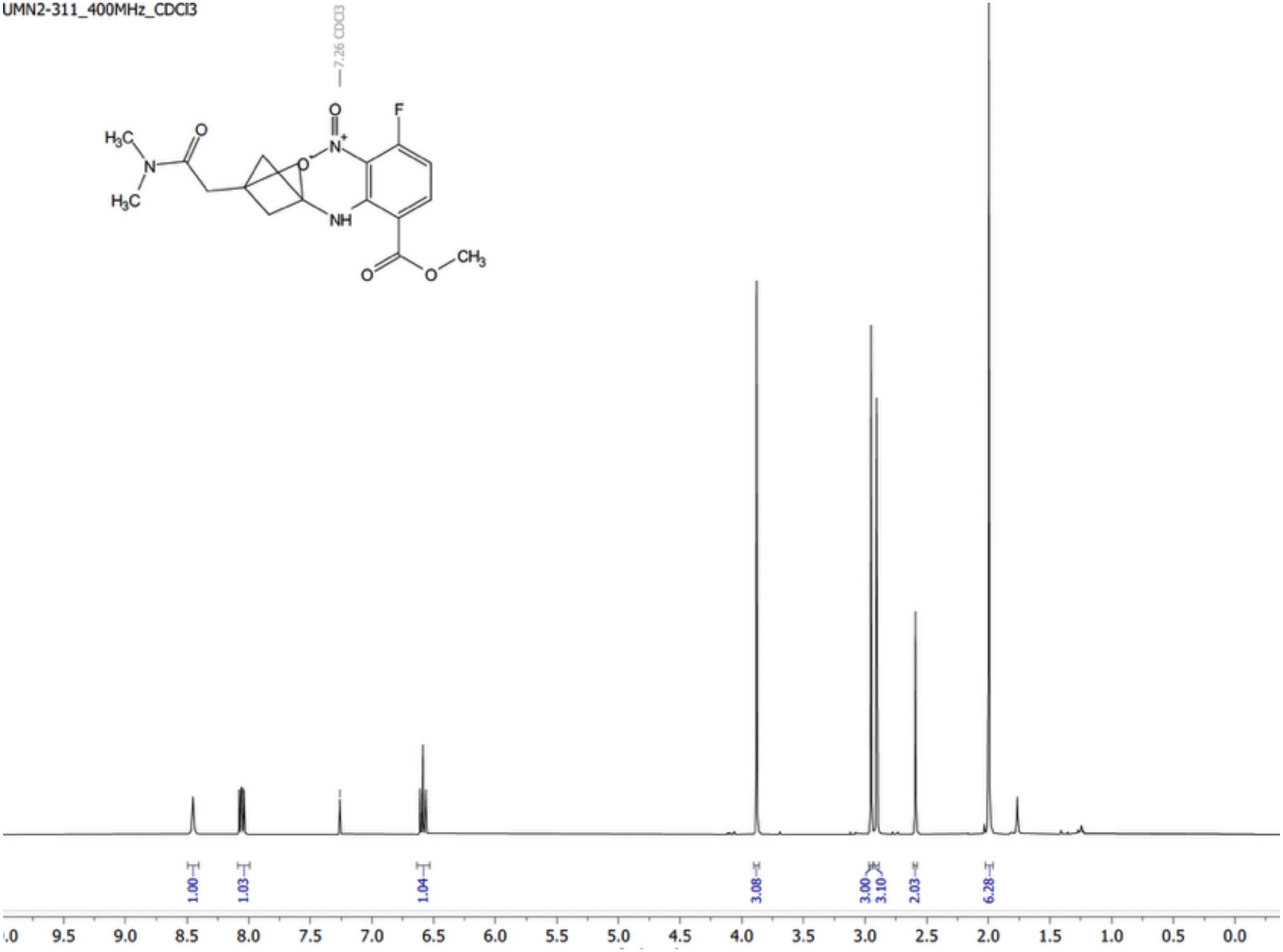

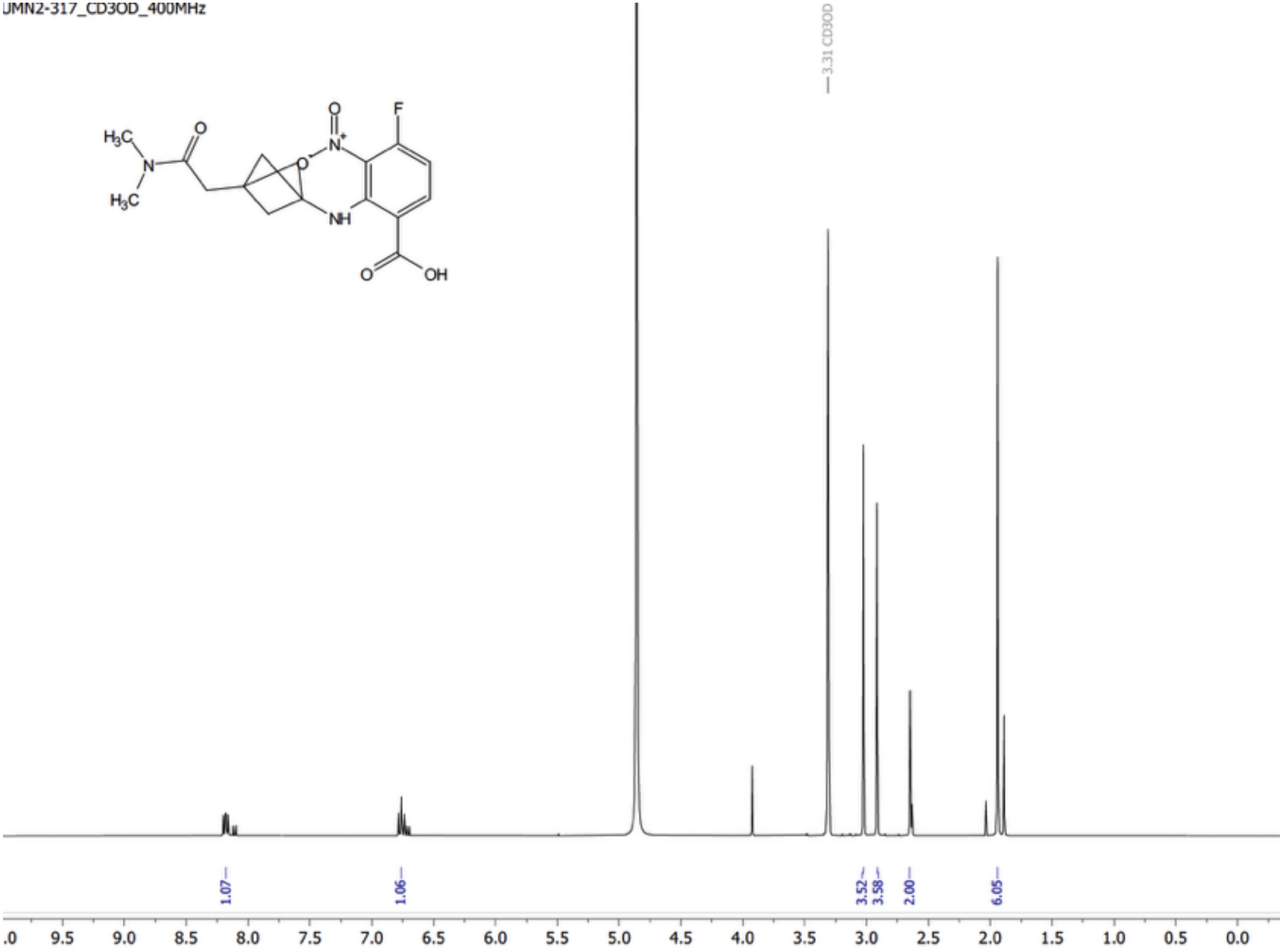

UMN2-317_CD3OD_400MHz
3.31 CD3OD
H3C
H3C
N
O
O
N+
O-
F
NH
O
OH
1.07
1.06
3.52
3.58
2.00
6.05
.0 9.5 9.0 8.5 8.0 7.5 7.0 6.5 6.0 5.5 5.0 4.5 4.0 3.5 3.0 2.5 2.0 1.5 1.0 0.5 0.0

JMN2-321_CDCl3_400MHz

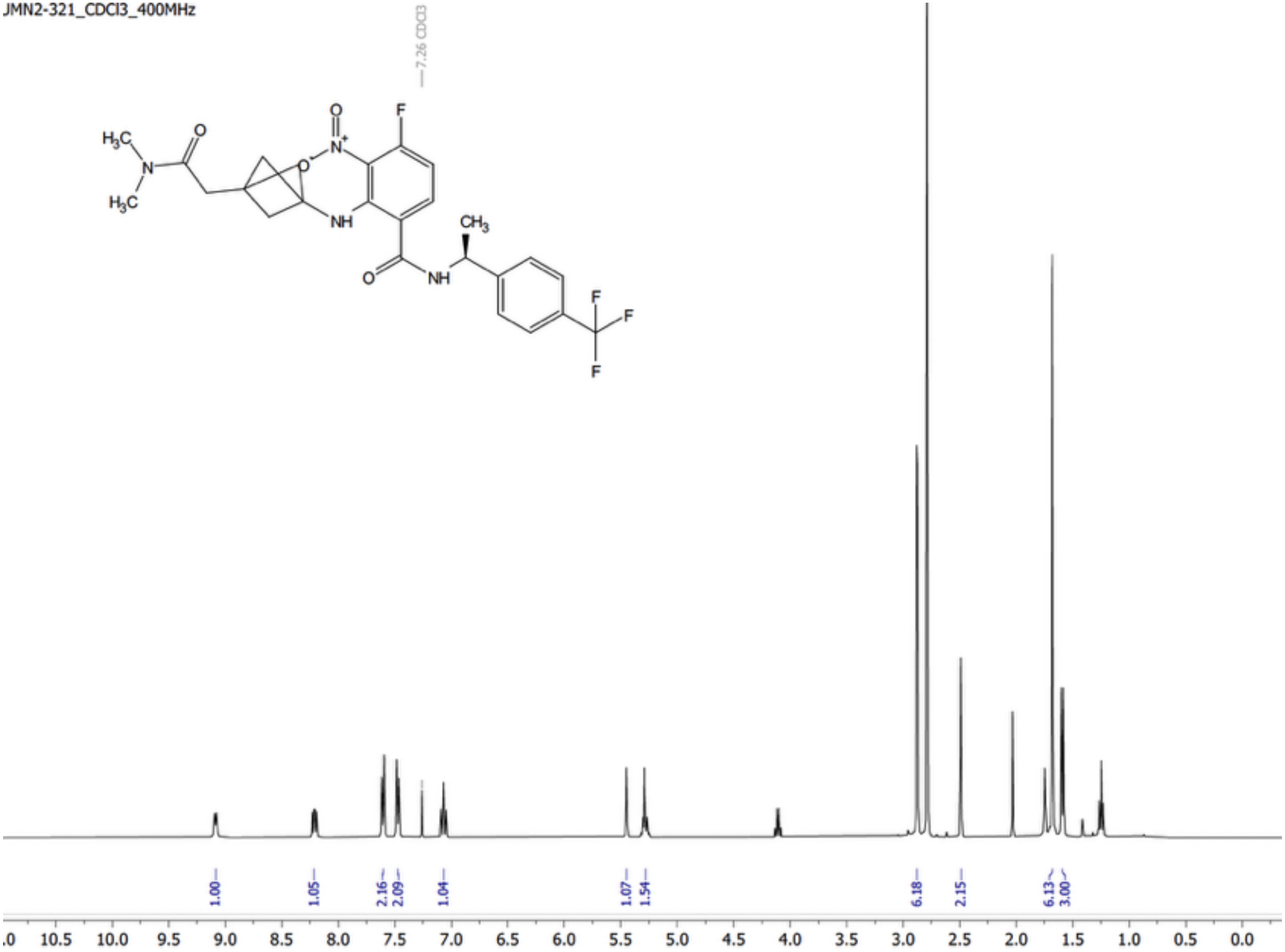

SPC-UMN-175_DMSO_400MHz

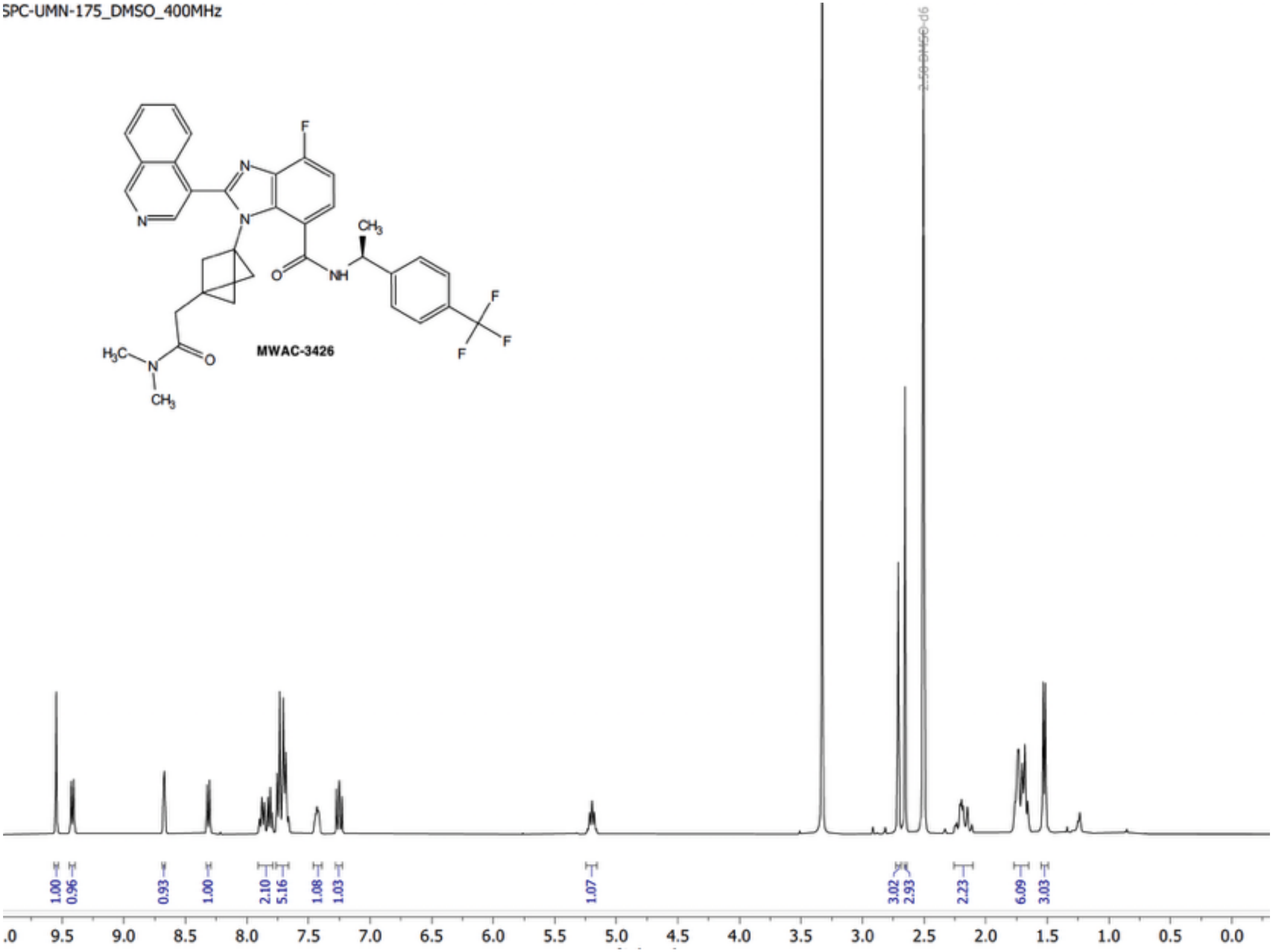

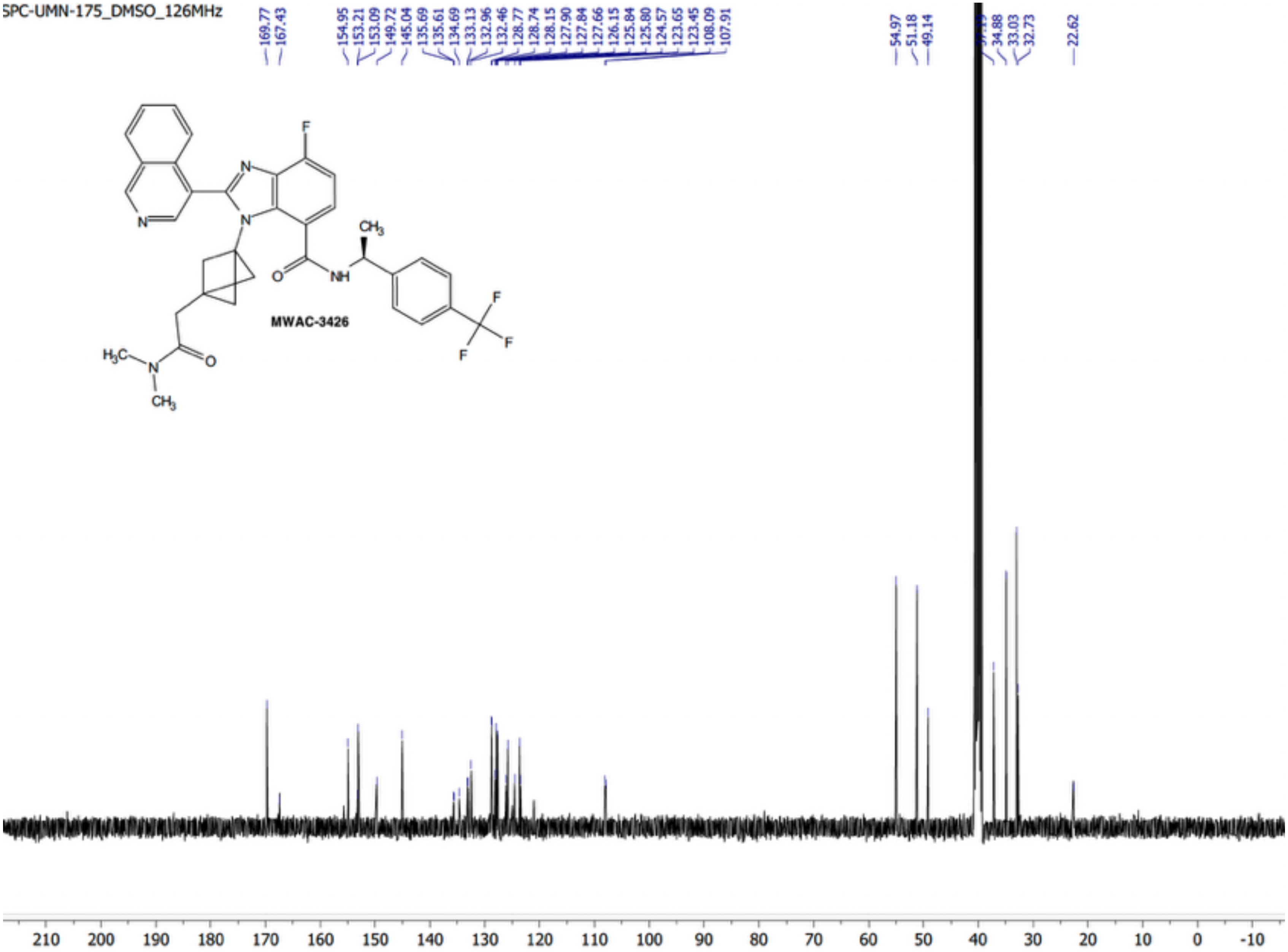

SPC-UMN-175_DMSO_126MHz
169.77
167.43
154.95
153.21
153.09
149.72
145.04
135.69
135.61
134.69
133.13
132.96
132.46
128.77
128.74
128.15
127.90
127.84
127.66
126.15
125.84
125.80
124.57
123.65
123.45
108.09
107.91
54.97
51.18
49.14
37.19
34.88
33.03
32.73
22.62
F
N
N
N
$CH_3$
O
NH
F
F
F
$H_3C$
N
O
$CH_3$
MWAC-3426
210 200 190 180 170 160 150 140 130 120 110 100 90 80 70 60 50 40 30 20 10 0 -10

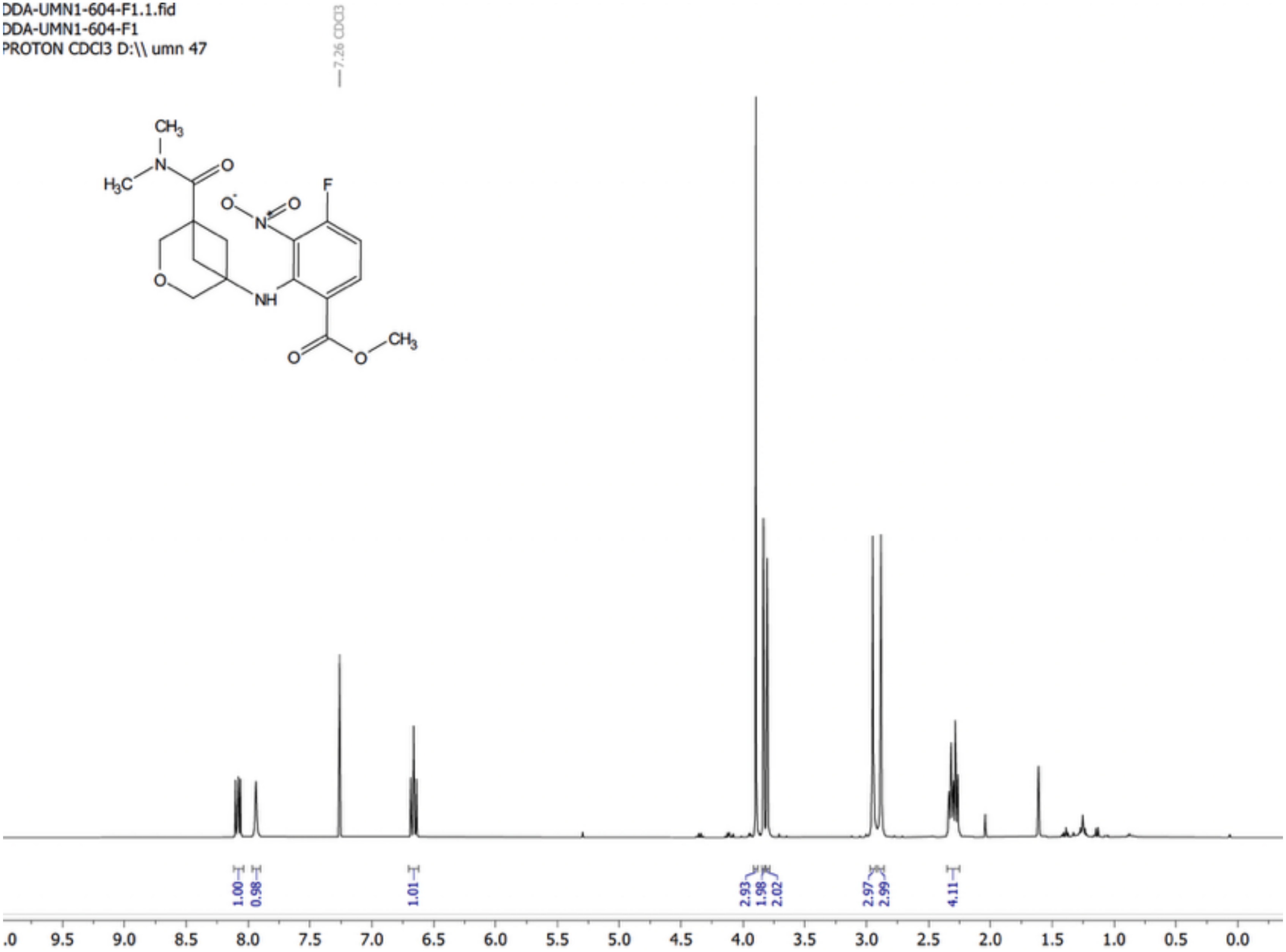

DDA-UMN1-604-F1.1.fid
DDA-UMN1-604-F1
PROTON CDCl3 D:\\ umn 47
7.26 CDCl3
$CH_3$
N
O
$H_3C$
F
$O^-$
$N^+$
O
O
NH
O
O
$CH_3$
1.00
0.98
1.01
2.93
1.98
2.02
2.97
2.99
4.11
.0 9.5 9.0 8.5 8.0 7.5 7.0 6.5 6.0 5.5 5.0 4.5 4.0 3.5 3.0 2.5 2.0 1.5 1.0 0.5 0.0

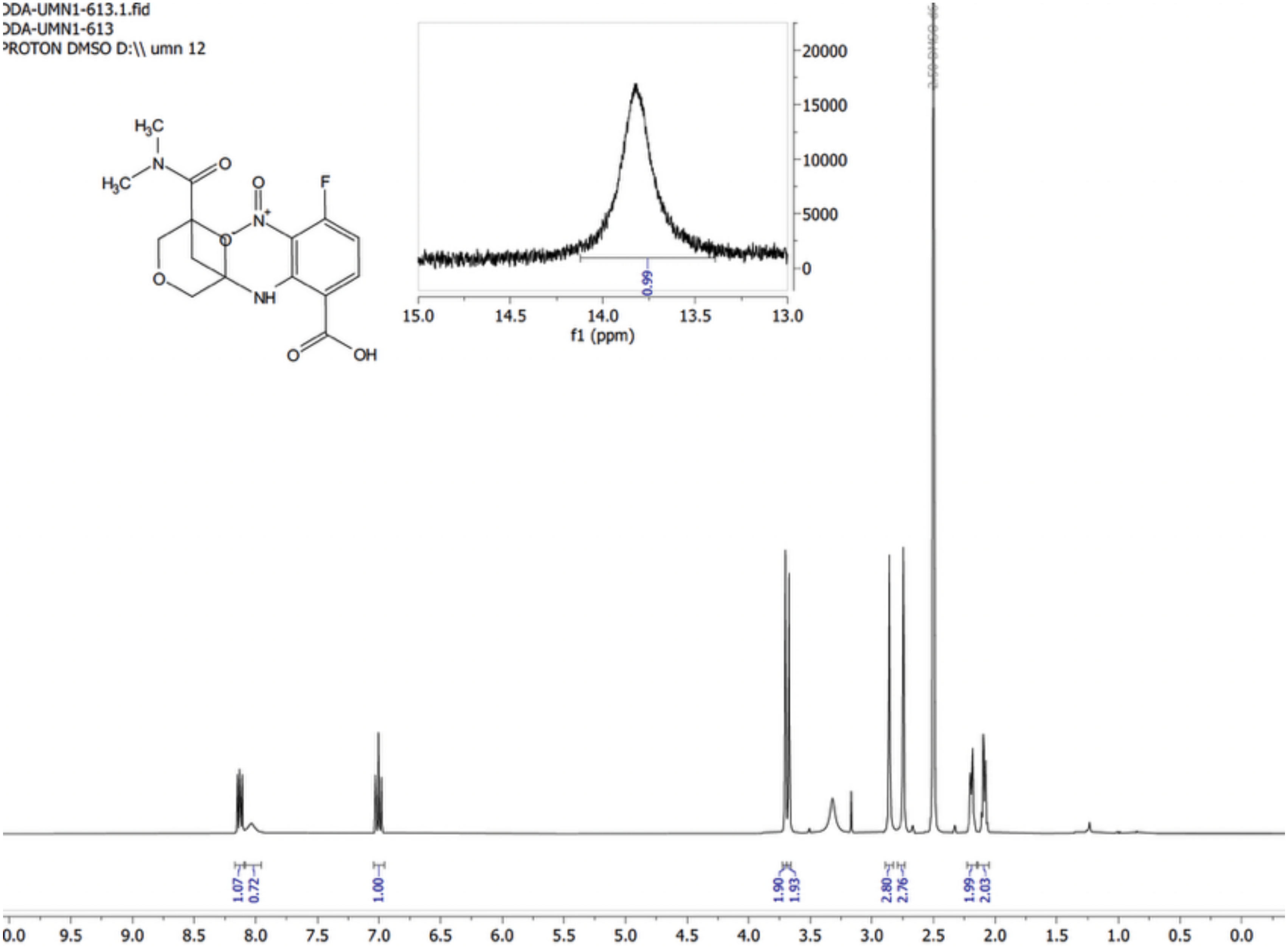

[illegible]DA-UMN1-613.1.fid
[illegible]DA-UMN1-613
PROTON DMSO D:\\ umn 12
$H_3C$
$H_3C$
N
O
O
$N^+$
$O^-$
F
O
NH
O
OH
20000
15000
10000
5000
0
0.99
15.0 14.5 14.0 13.5 13.0
f1 (ppm)
2.50 DMSO-d6
1.07
0.72
1.00
1.90
1.93
2.80
2.76
1.99
2.03
[illegible]0.0 9.5 9.0 8.5 8.0 7.5 7.0 6.5 6.0 5.5 5.0 4.5 4.0 3.5 3.0 2.5 2.0 1.5 1.0 0.5 0.0

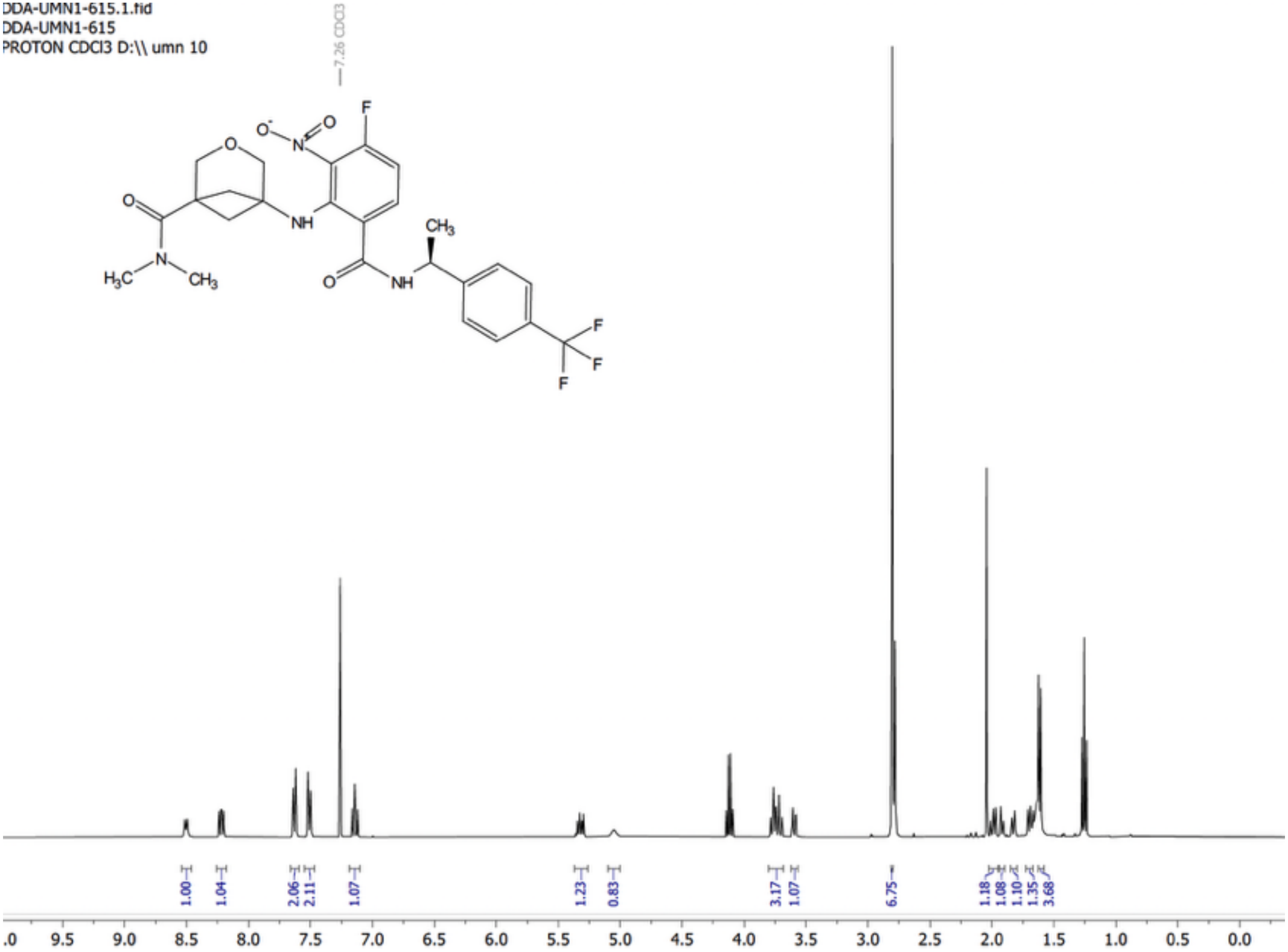

DDA-UMN1-615.1.fid
DDA-UMN1-615
PROTON CDCl3 D:\\ umn 10
7.26 CDCl3
O
$O^-$
$N^+$
O
F
O
NH
N
$H_3C$
$CH_3$
$CH_3$
O
NH
F
F
F
1.00
1.04
2.06
2.11
1.07
1.23
0.83
3.17
1.07
6.75
1.18
1.08
1.10
1.35
3.68
.0 9.5 9.0 8.5 8.0 7.5 7.0 6.5 6.0 5.5 5.0 4.5 4.0 3.5 3.0 2.5 2.0 1.5 1.0 0.5 0.0

SPC-UMN-204_400MHz_CD3CN

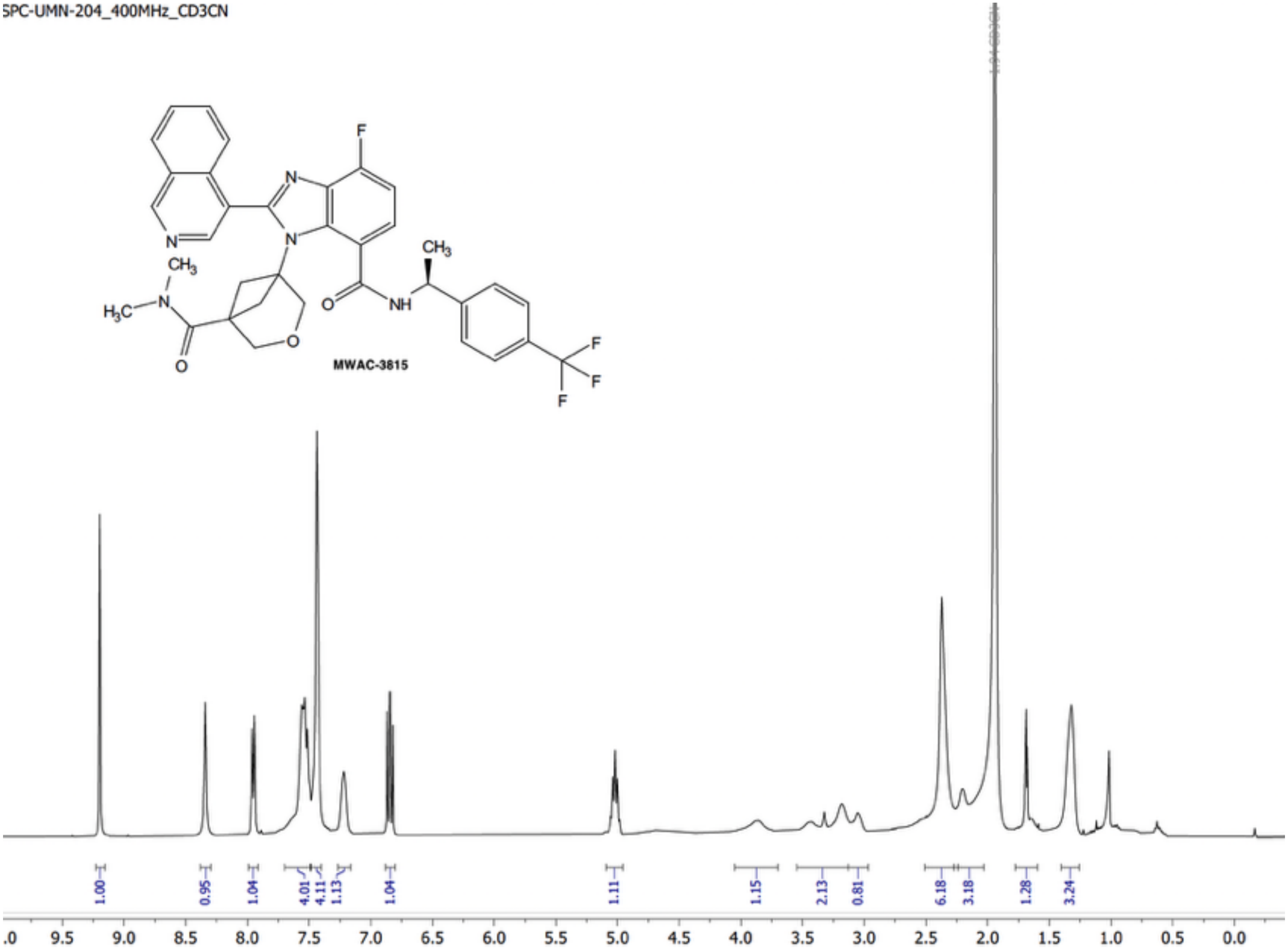

SPC-UMN-204_126MHz_DMSO

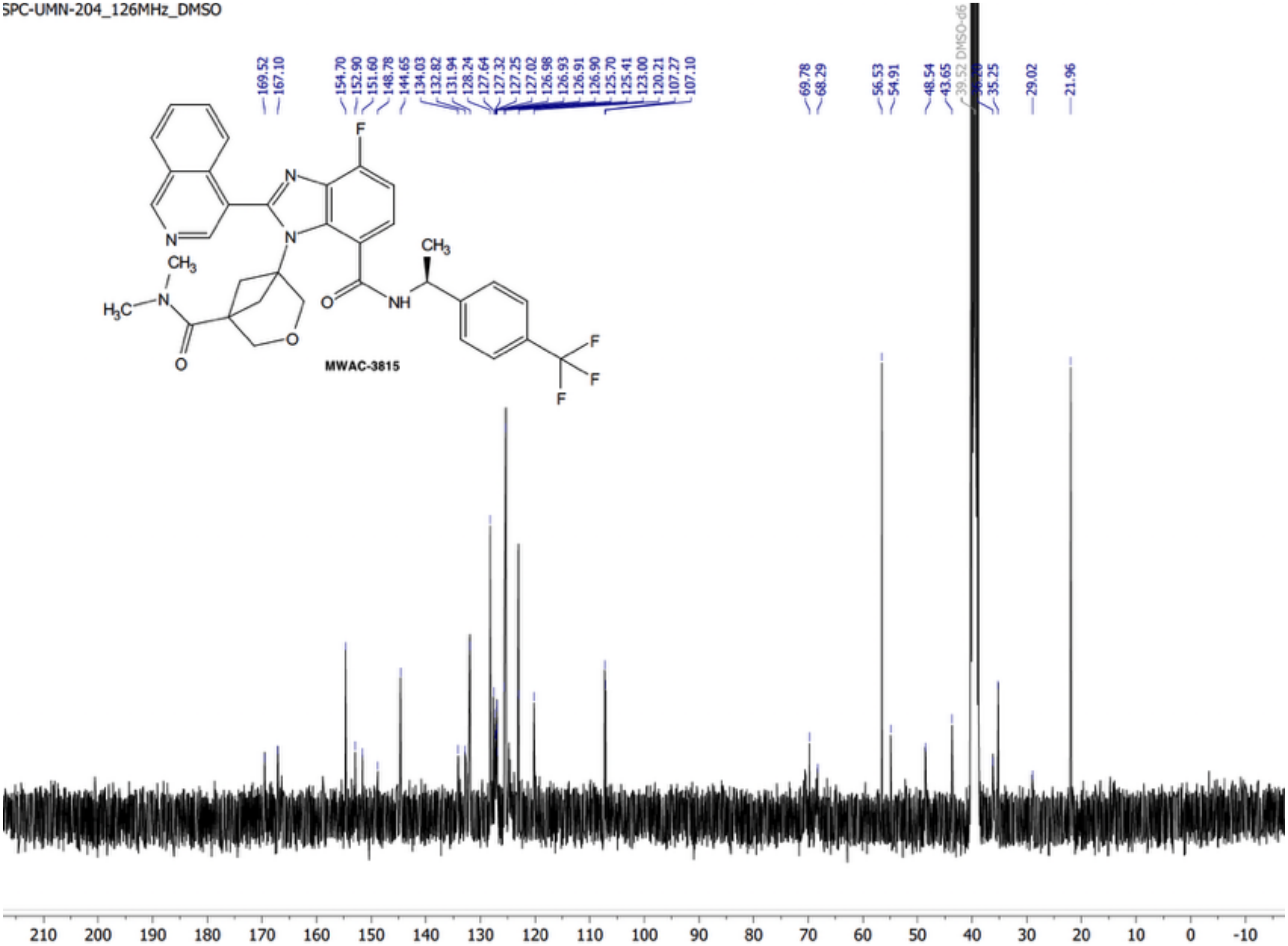

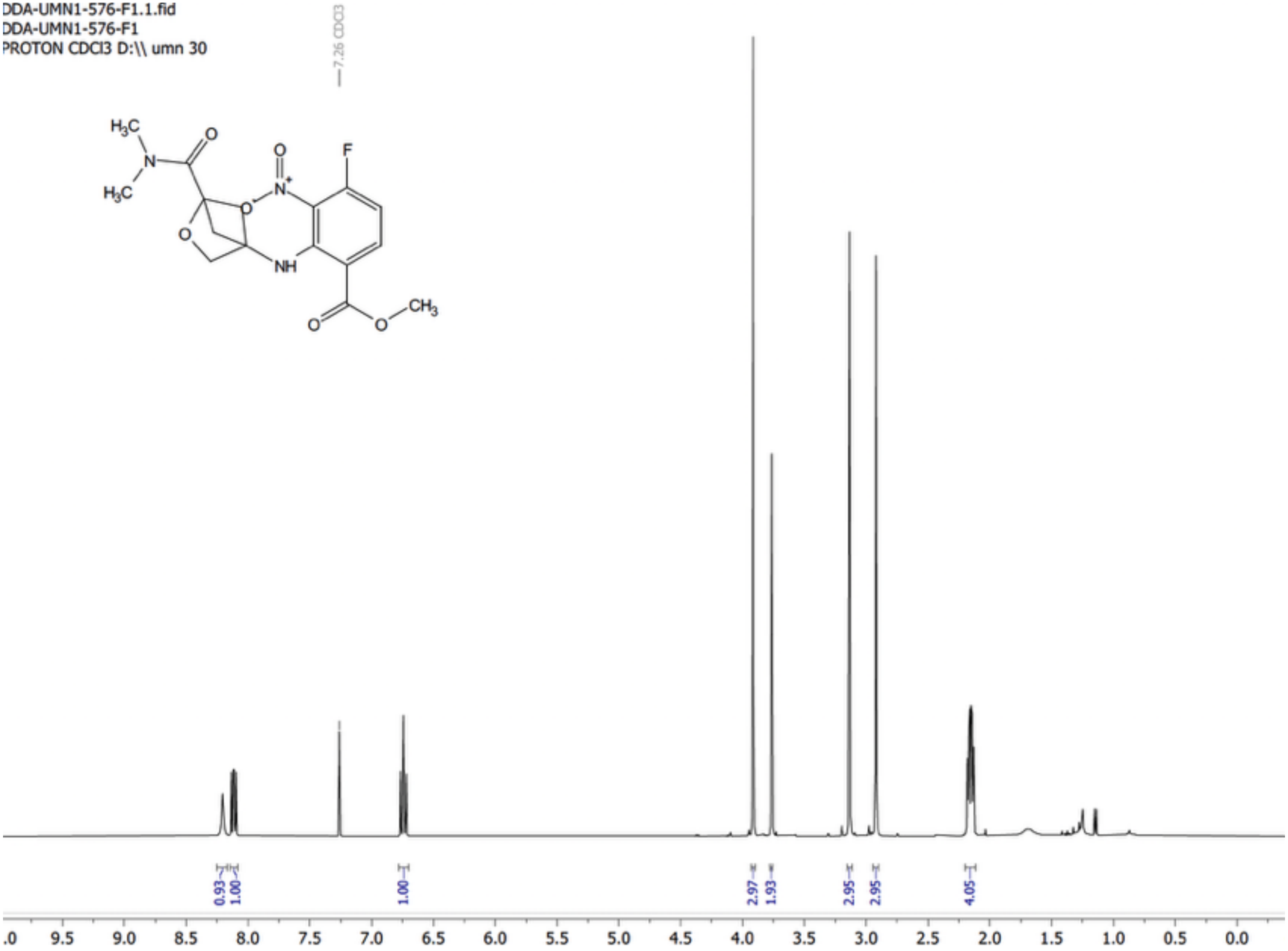

DDA-UMN1-576-F1.1.fid
DDA-UMN1-576-F1
PROTON CDCl3 D:\\ umn 30
7.26 CDCl3
$H_3C$
$H_3C$
N
O
O
$N^+$
$O^-$
F
O
NH
O
O
$CH_3$
0.93
1.00
1.00
2.97
1.93
2.95
2.95
4.05
.0 9.5 9.0 8.5 8.0 7.5 7.0 6.5 6.0 5.5 5.0 4.5 4.0 3.5 3.0 2.5 2.0 1.5 1.0 0.5 0.0

DDA-UMN1-583.1.fid
DDA-UMN1-583
PROTON MeOD D:\\ umn 7

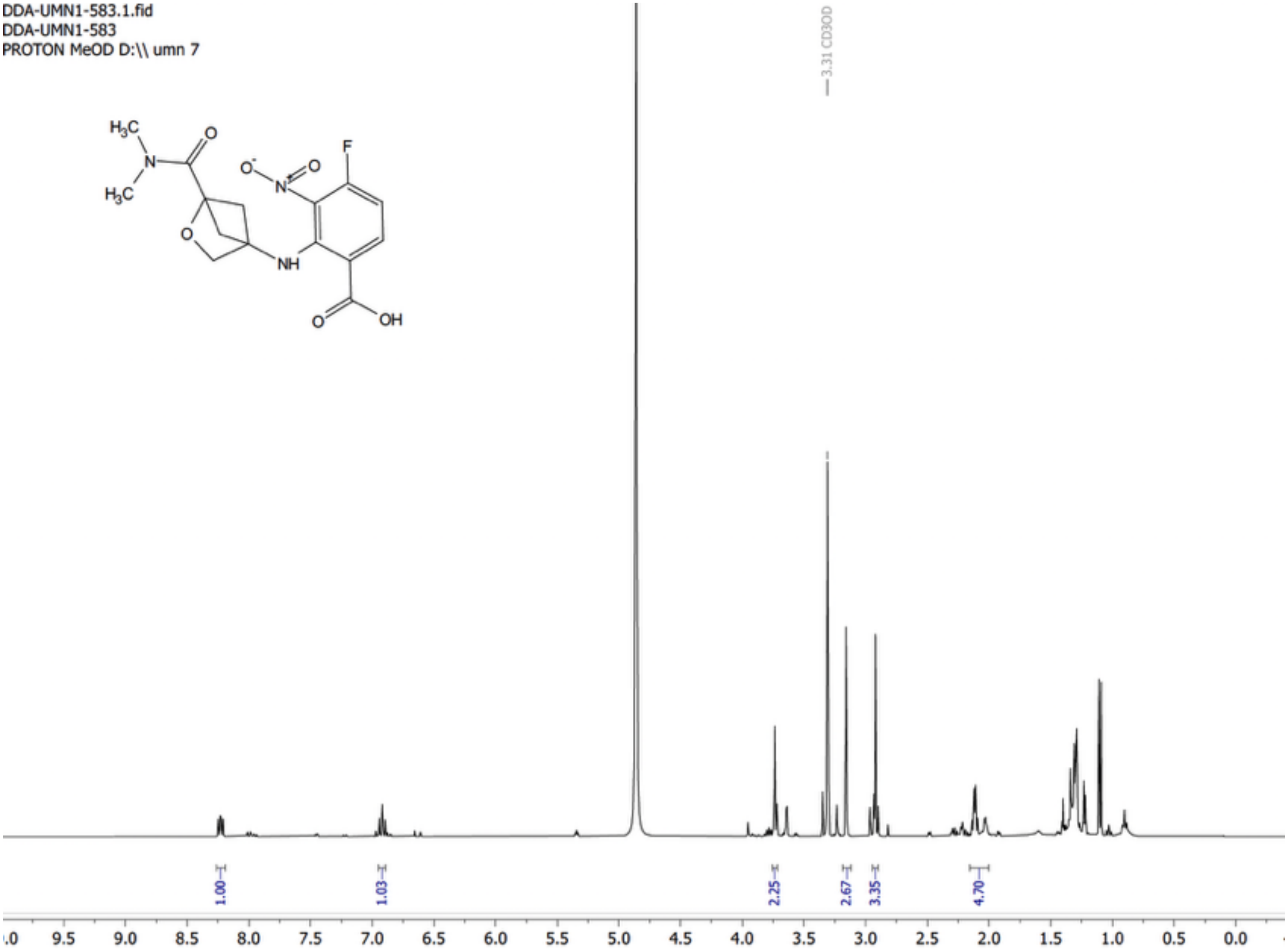

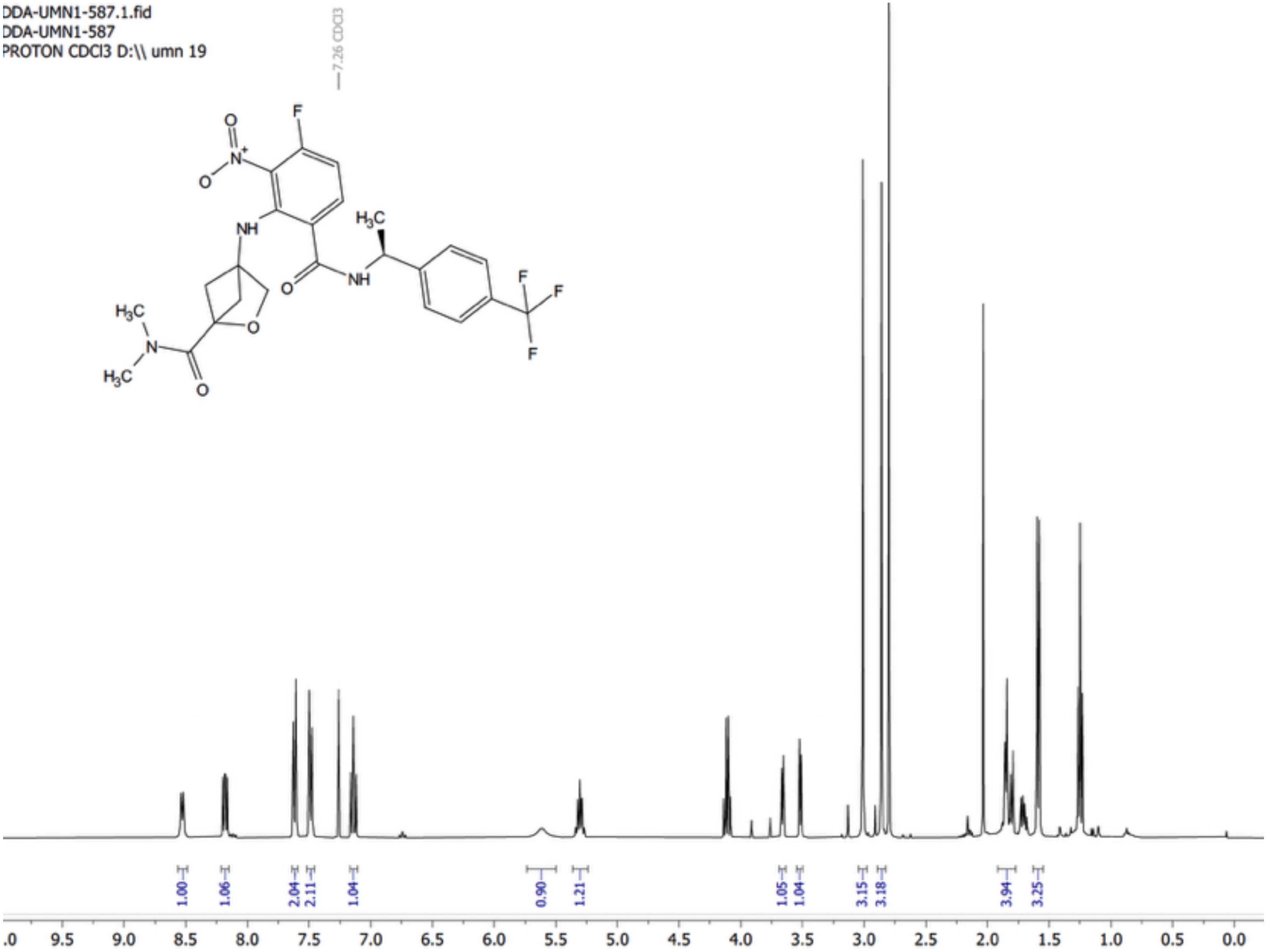

DDA-UMN1-587.1.fid
DDA-UMN1-587
PROTON CDCl3 D:\\ umn 19
—7.26 CDCl3
F
O
N+
O-
NH
H3C
O
NH
F
F
F
H3C
N
H3C
O
O
1.00
1.06
2.04
2.11
1.04
0.90
1.21
1.05
1.04
3.15
3.18
3.94
3.25
.0 9.5 9.0 8.5 8.0 7.5 7.0 6.5 6.0 5.5 5.0 4.5 4.0 3.5 3.0 2.5 2.0 1.5 1.0 0.5 0.0

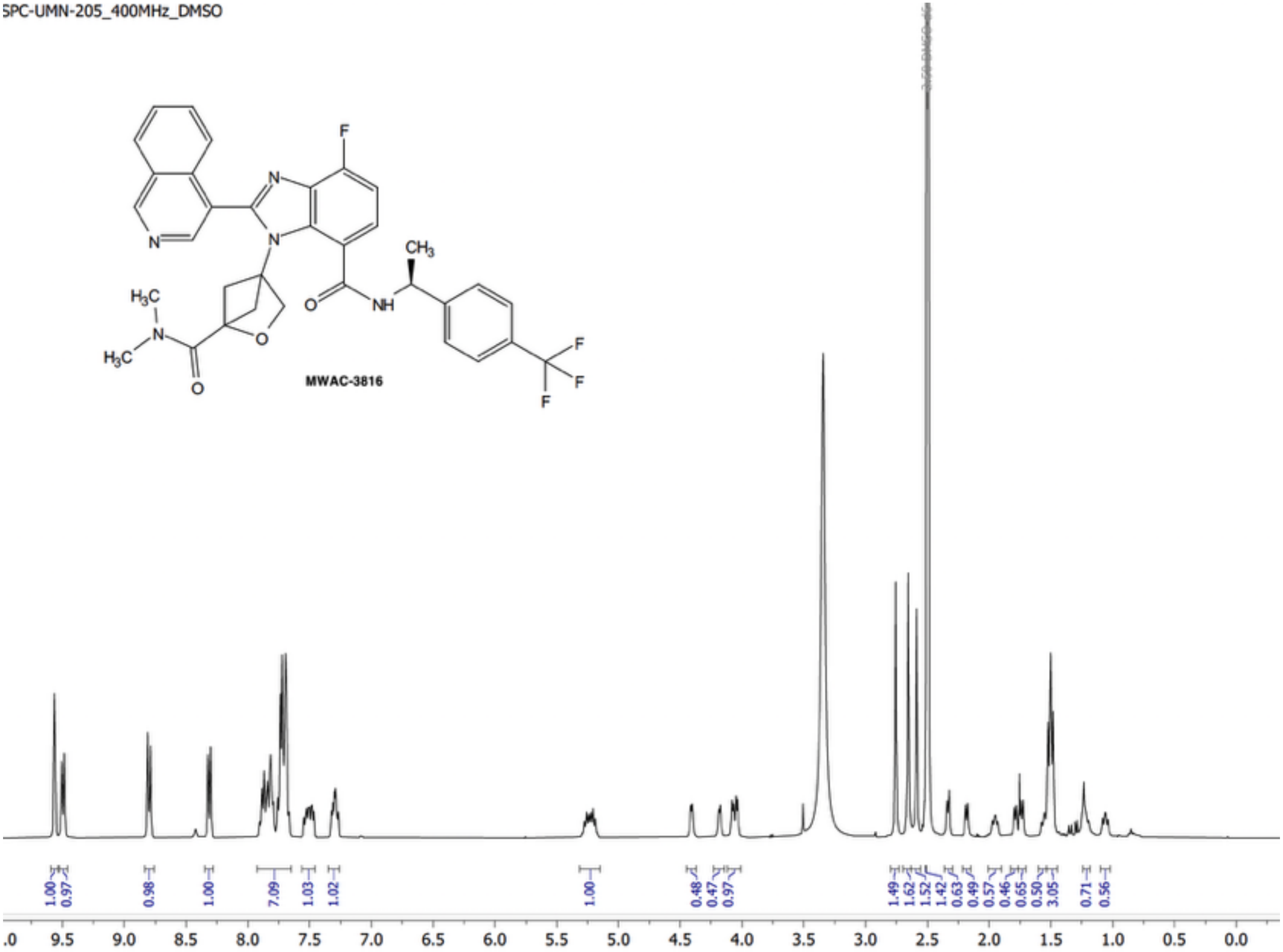

SPC-UMN-205_400MHz_DMSO
2.50 DMSO-d6
F
N
N
N
$CH_3$
O
NH
$H_3C$
N
$H_3C$
O
O
F
F
F
MWAC-3816
1.00
0.97
0.98
1.00
7.09
1.03
1.02
1.00
0.48
0.47
0.97
1.49
1.62
1.52
1.42
0.63
0.49
0.57
0.46
0.65
0.50
3.05
0.71
0.56
.0 9.5 9.0 8.5 8.0 7.5 7.0 6.5 6.0 5.5 5.0 4.5 4.0 3.5 3.0 2.5 2.0 1.5 1.0 0.5 0.0

SPC-UMN-205_126MHz_DMSO

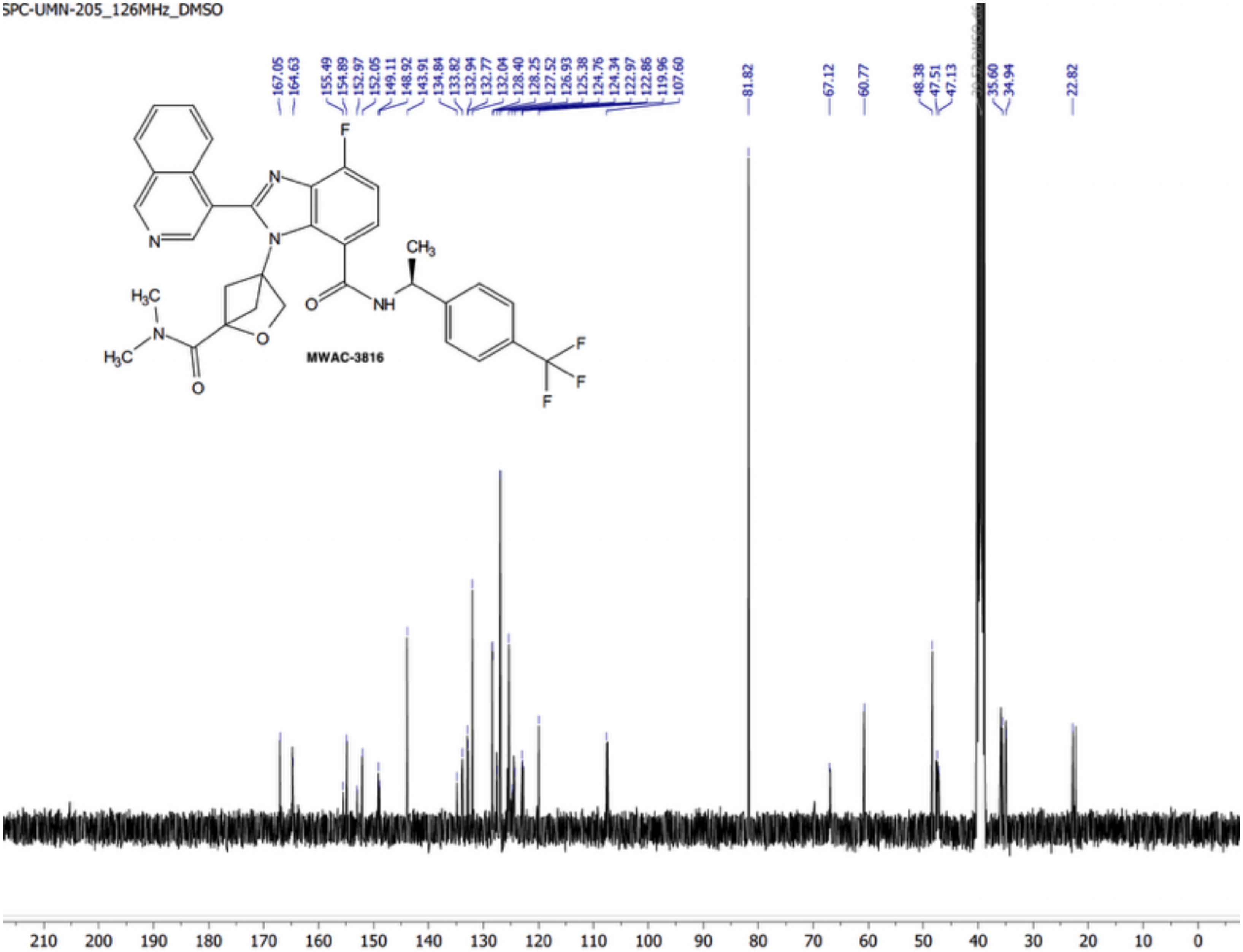

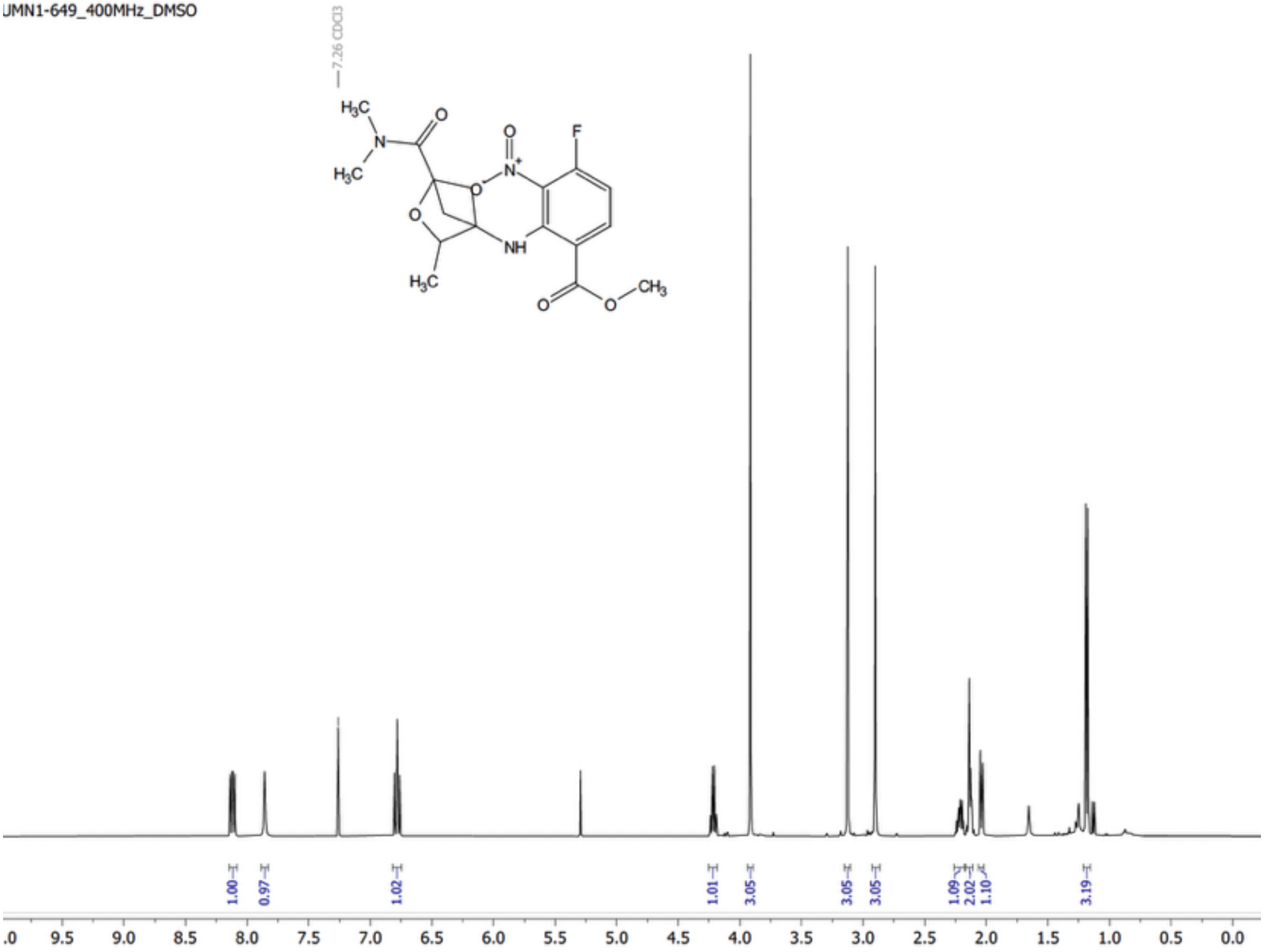

UMN1-649_400MHz_DMSO
7.26 CDCl3
$H_3C$
$H_3C$
N
O
O
O
$N^+$
$O^-$
F
NH
$H_3C$
O
O
$CH_3$
1.00
0.97
1.02
1.01
3.05
3.05
3.05
1.09
2.02
1.10
3.19
.0 9.5 9.0 8.5 8.0 7.5 7.0 6.5 6.0 5.5 5.0 4.5 4.0 3.5 3.0 2.5 2.0 1.5 1.0 0.5 0.0

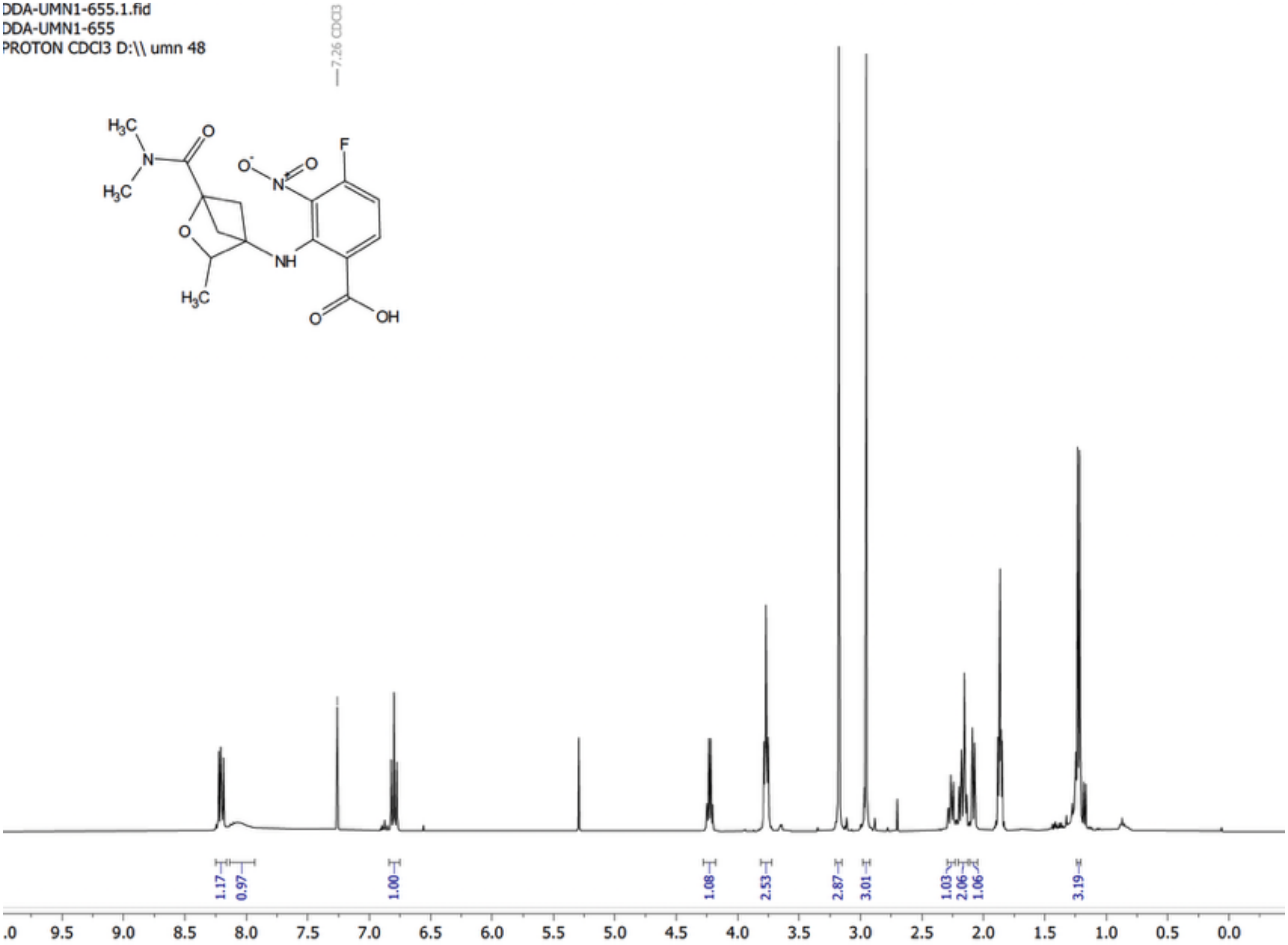

DDA-UMN1-655.1.fid
DDA-UMN1-655
PROTON CDCl3 D:\\ umn 48
7.26 CDCl3
$H_3C$
$H_3C$
N
O
O
$H_3C$
NH
$O^-$
$N^+$
O
F
O
OH
1.17
0.97
1.00
1.08
2.53
2.87
3.01
1.03
2.06
1.06
3.19
.0 9.5 9.0 8.5 8.0 7.5 7.0 6.5 6.0 5.5 5.0 4.5 4.0 3.5 3.0 2.5 2.0 1.5 1.0 0.5 0.0

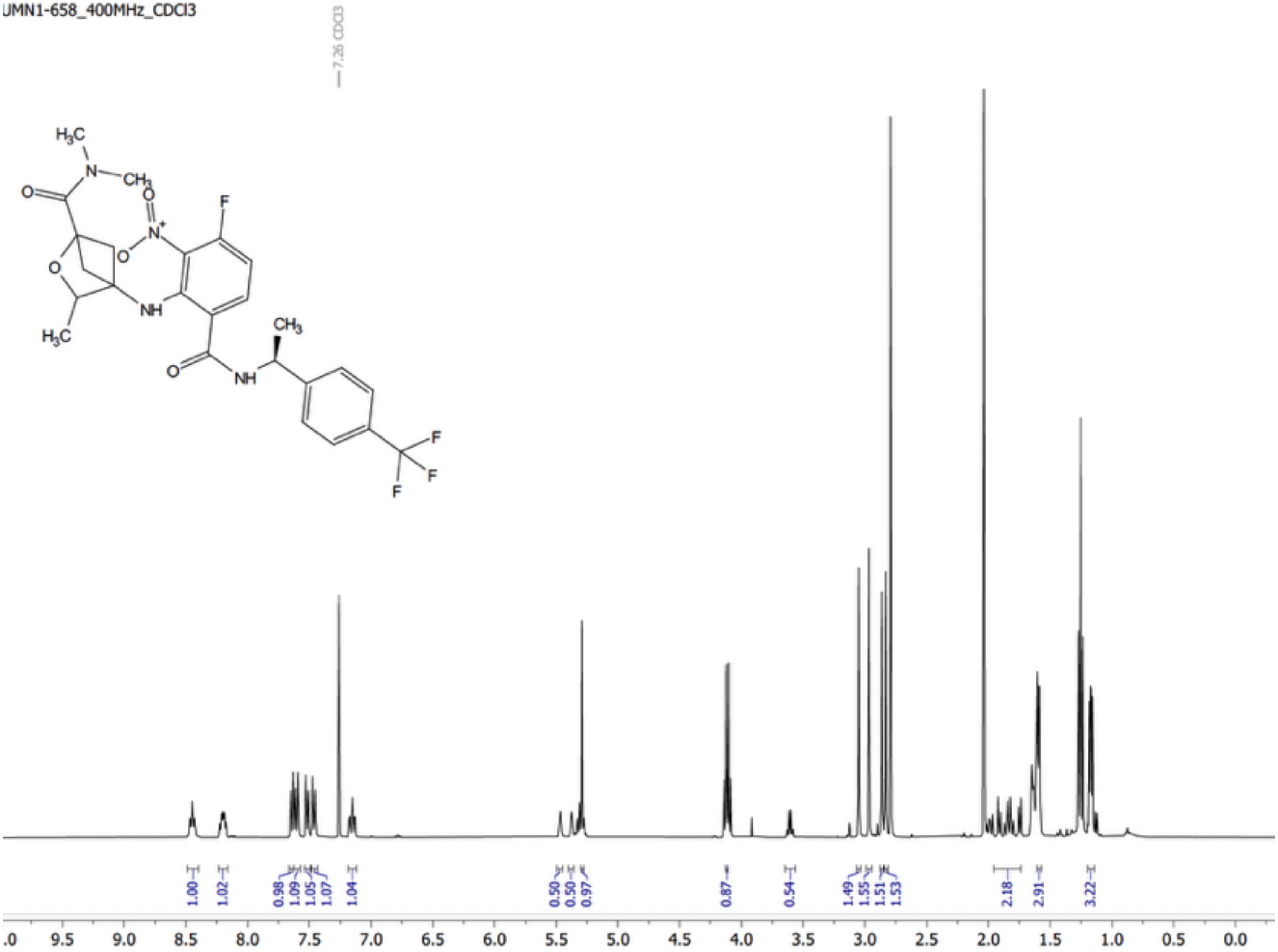

JMN1-658_400MHz_CDCl3
7.26 CDCl3
$H_3C$
N
$CH_3$
O
O
$N^+$
$O^-$
F
O
NH
$H_3C$
$CH_3$
O
NH
F
F
F
1.00
1.02
0.98
1.09
1.05
1.07
1.04
0.50
0.50
0.97
0.87
0.54
1.49
1.55
1.51
1.53
2.18
2.91
3.22
.0 9.5 9.0 8.5 8.0 7.5 7.0 6.5 6.0 5.5 5.0 4.5 4.0 3.5 3.0 2.5 2.0 1.5 1.0 0.5 0.0

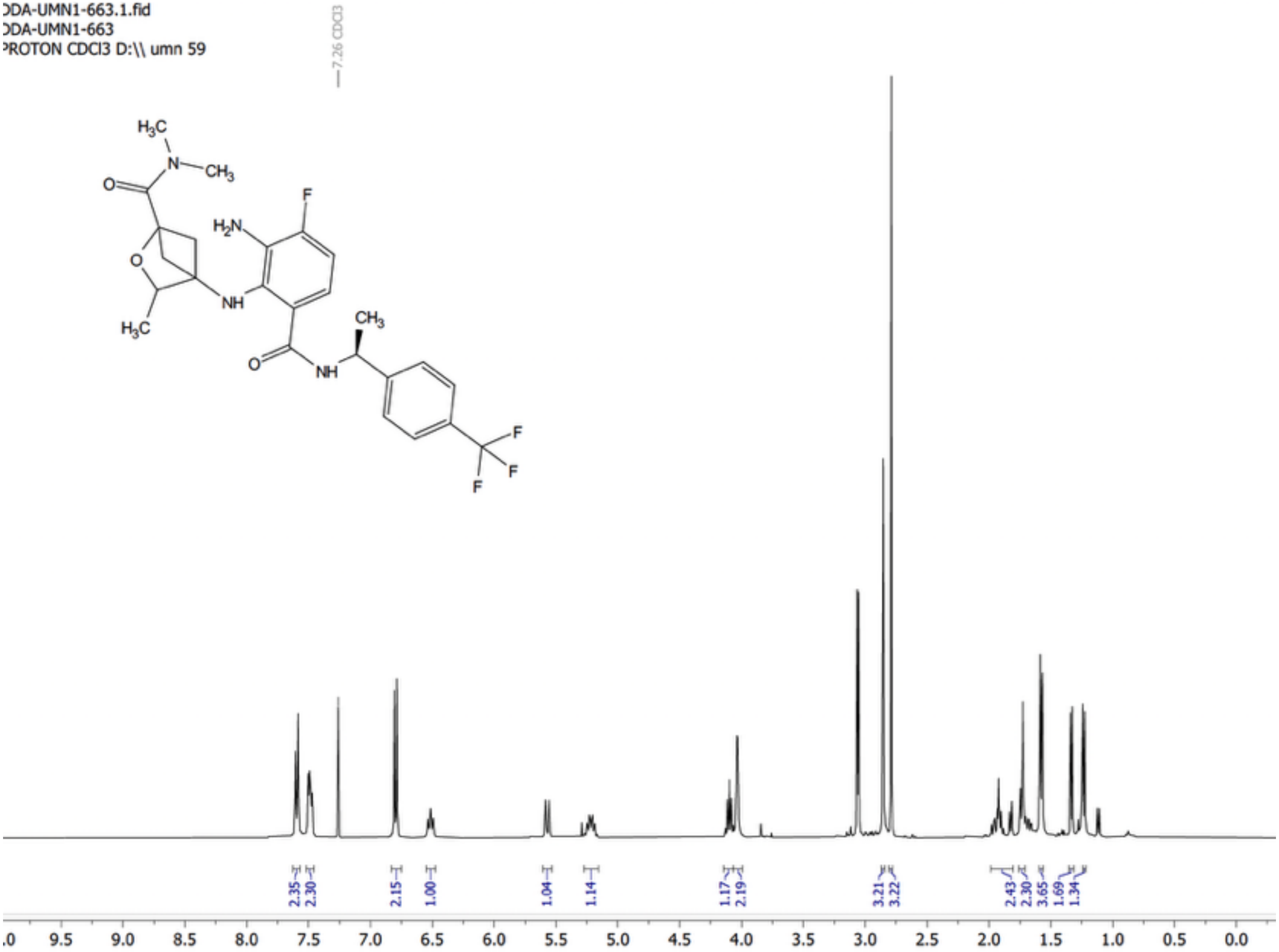

DDA-UMN1-663.1.fid
DDA-UMN1-663
PROTON CDCl3 D:\\ umn 59
7.26 CDCl3
$H_3C$
N
$CH_3$
O
F
$H_2N$
O
NH
$H_3C$
$CH_3$
O
NH
F
F
F
2.35
2.30
2.15
1.00
1.04
1.14
1.17
2.19
3.21
3.22
2.43
2.30
3.65
1.69
1.34
.0 9.5 9.0 8.5 8.0 7.5 7.0 6.5 6.0 5.5 5.0 4.5 4.0 3.5 3.0 2.5 2.0 1.5 1.0 0.5 0.0

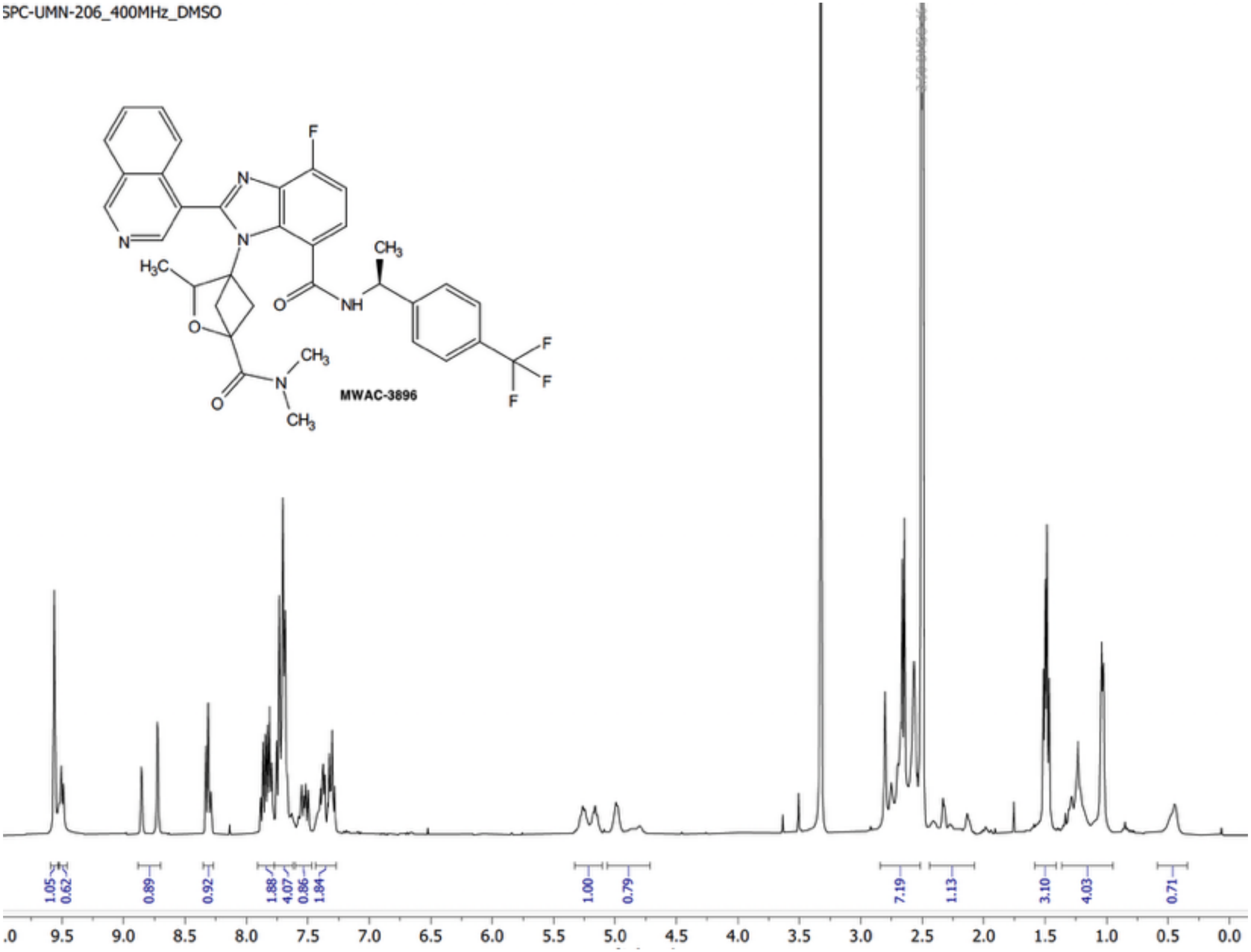

SPC-UMN-206_400MHz_DMSO
F
N
N
N
$H_3C$
O
O
NH
$CH_3$
F
F
F
O
N
$CH_3$
$CH_3$
MWAC-3896
1.05
0.62
0.89
0.92
1.88
4.07
0.86
1.84
1.00
0.79
7.19
1.13
3.10
4.03
0.71
.0 9.5 9.0 8.5 8.0 7.5 7.0 6.5 6.0 5.5 5.0 4.5 4.0 3.5 3.0 2.5 2.0 1.5 1.0 0.5 0.0

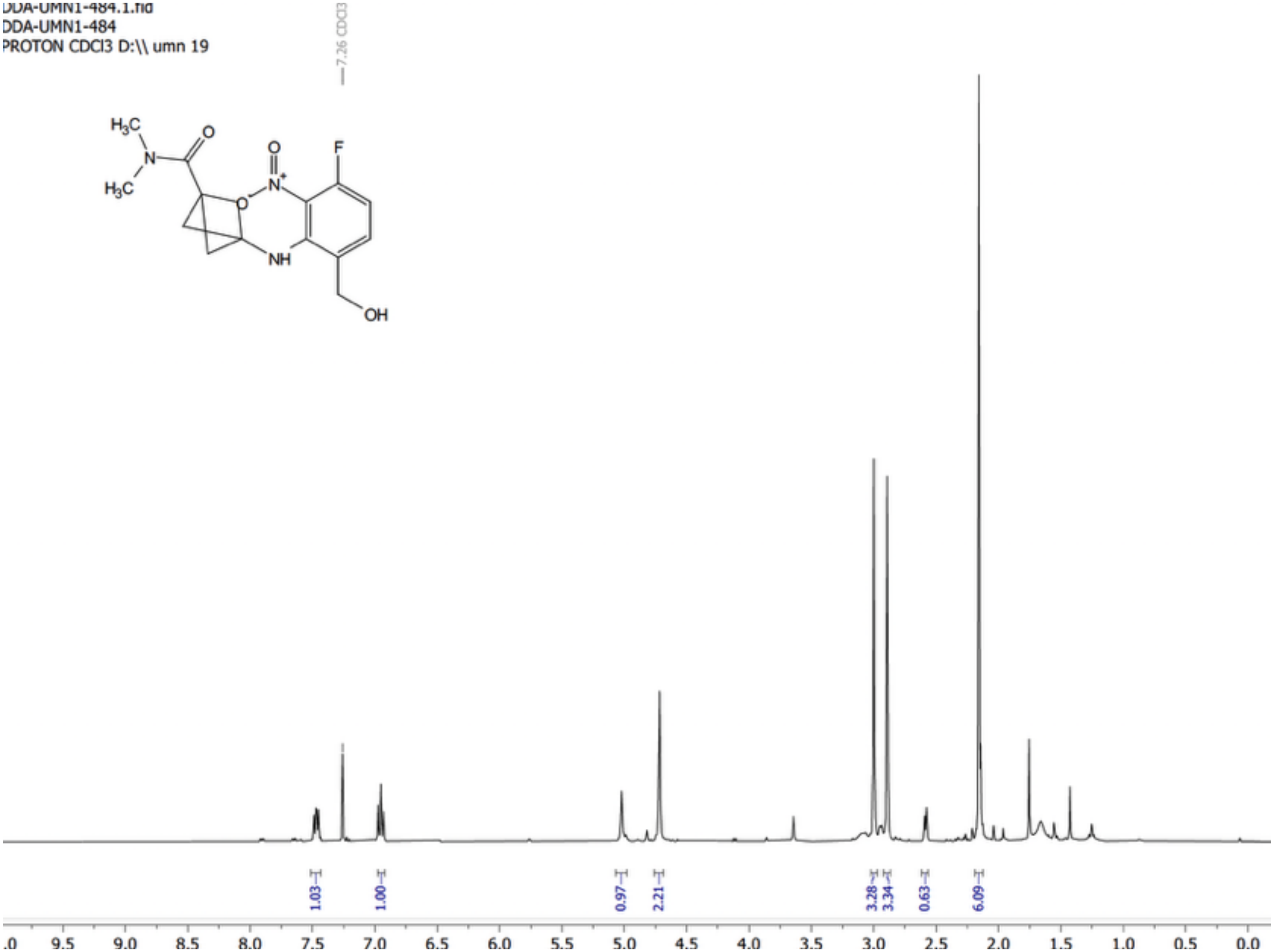

DDA-UMN1-484.1.fid
DDA-UMN1-484
PROTON CDCl3 D:\\ umn 19
7.26 CDCl3
$H_3C$
$H_3C$
N
O
O
$N^+$
$O^-$
F
NH
OH
1.03
1.00
0.97
2.21
3.28
3.34
0.63
6.09
.0 9.5 9.0 8.5 8.0 7.5 7.0 6.5 6.0 5.5 5.0 4.5 4.0 3.5 3.0 2.5 2.0 1.5 1.0 0.5 0.0

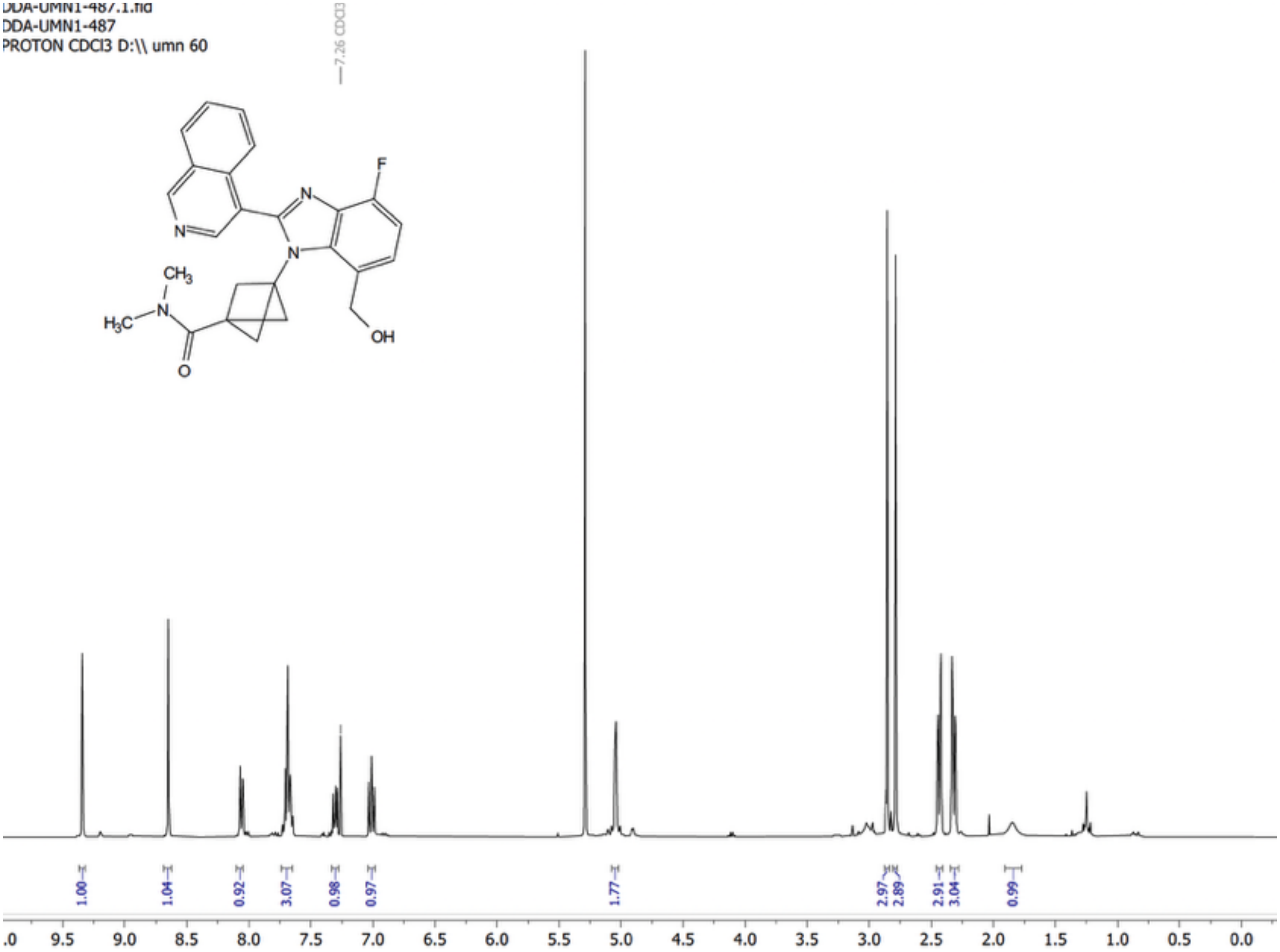

DDA-UMN1-487.1.fid
DDA-UMN1-487
PROTON CDCl3 D:\\ umn 60
7.26 CDCl3
F
N
N
N
$CH_3$
N
$H_3C$
O
OH
1.00
1.04
0.92
3.07
0.98
0.97
1.77
2.97
2.89
2.91
3.04
0.99
.0 9.5 9.0 8.5 8.0 7.5 7.0 6.5 6.0 5.5 5.0 4.5 4.0 3.5 3.0 2.5 2.0 1.5 1.0 0.5 0.0

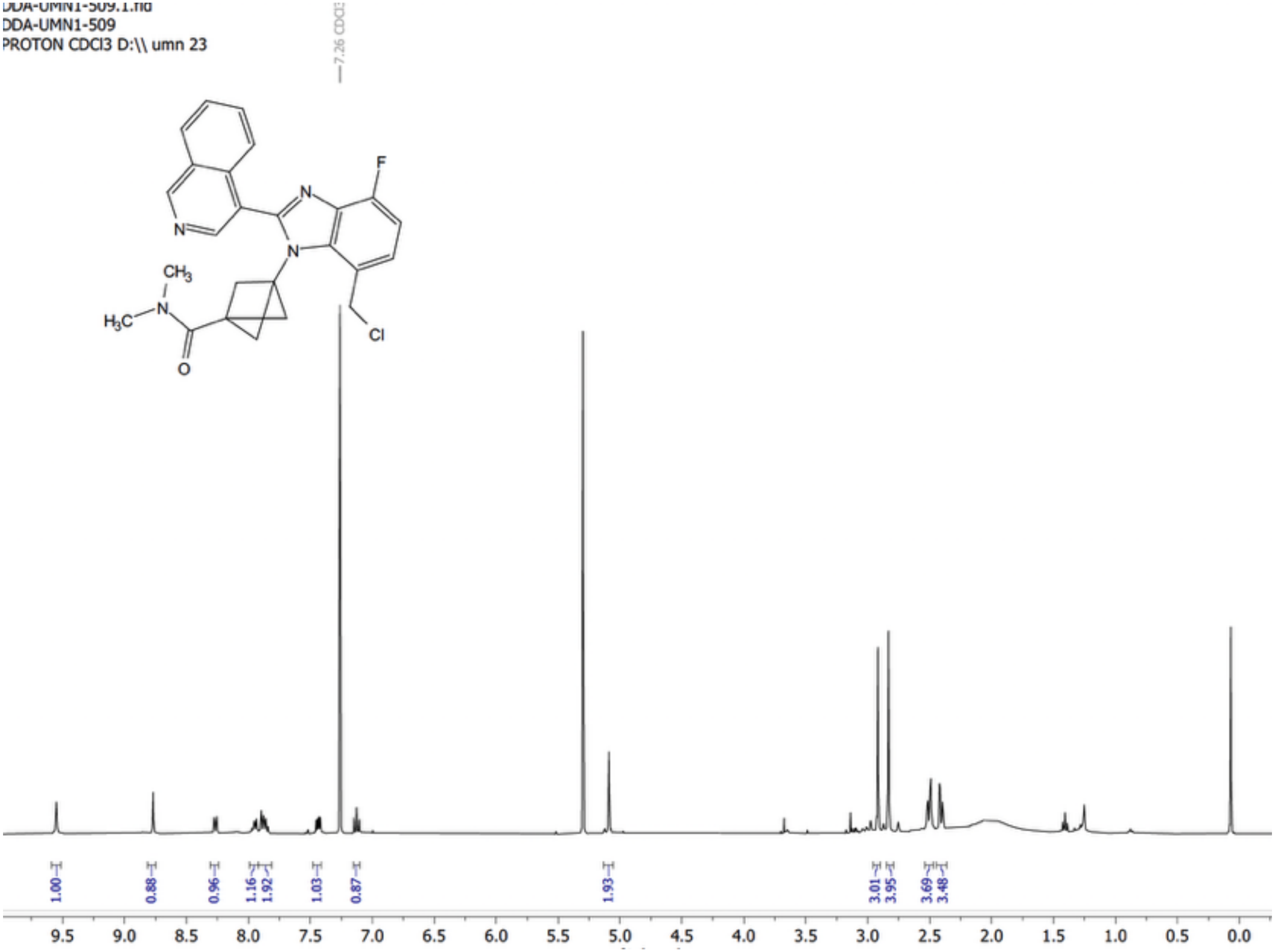

DDA-UMN1-509.1.fid
DDA-UMN1-509
PROTON CDCl3 D:\\ umn 23
7.26 CDCl3
F
N
N
N
CH₃
H₃C
N
O
Cl
1.00
0.88
0.96
1.16
1.92
1.03
0.87
1.93
3.01
3.95
3.69
3.48
9.5 9.0 8.5 8.0 7.5 7.0 6.5 6.0 5.5 5.0 4.5 4.0 3.5 3.0 2.5 2.0 1.5 1.0 0.5 0.0

SPC-UMN-179_400MHz_DMSO

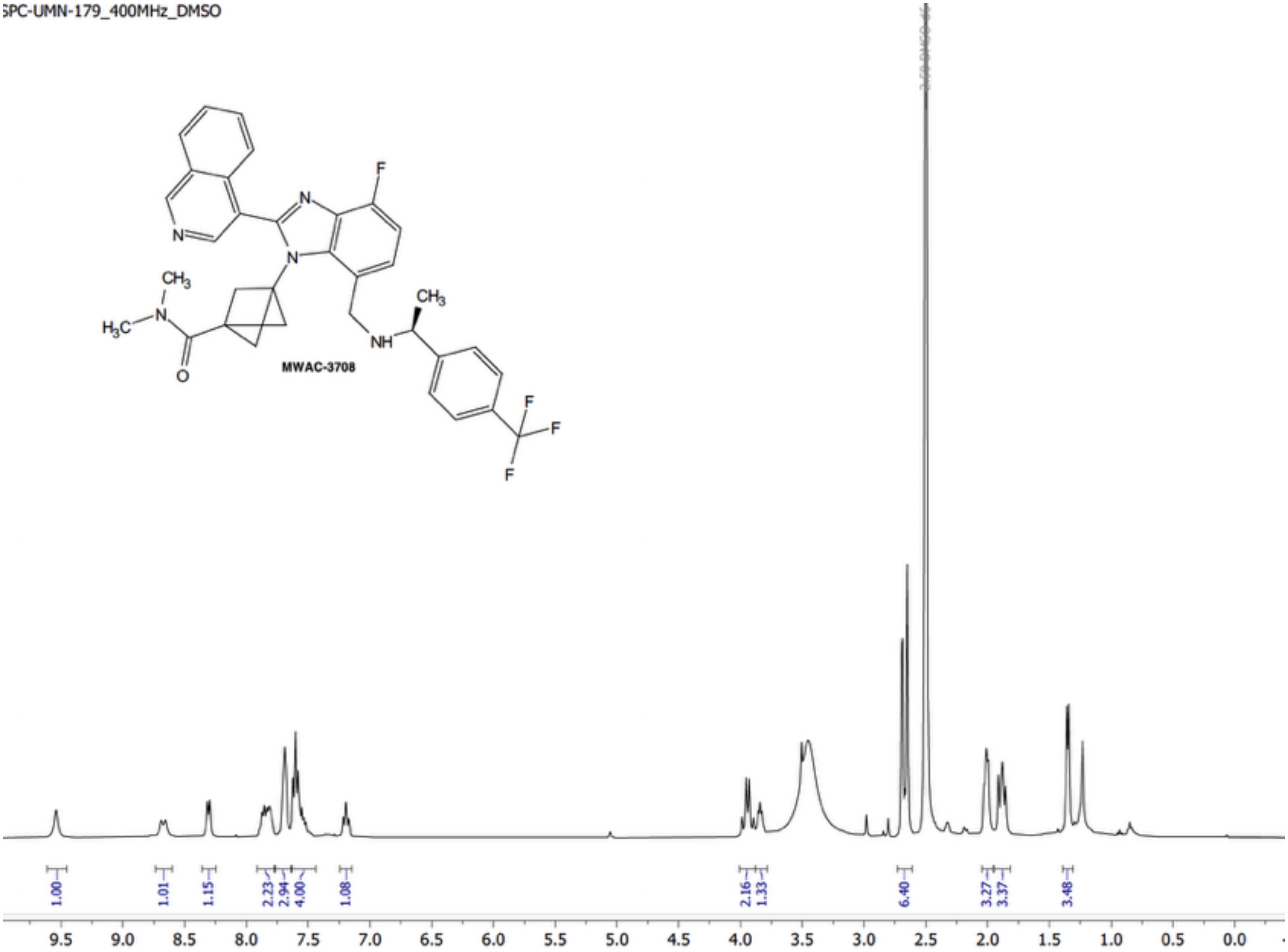

SPC-UMN-179_126MHz_DMSO

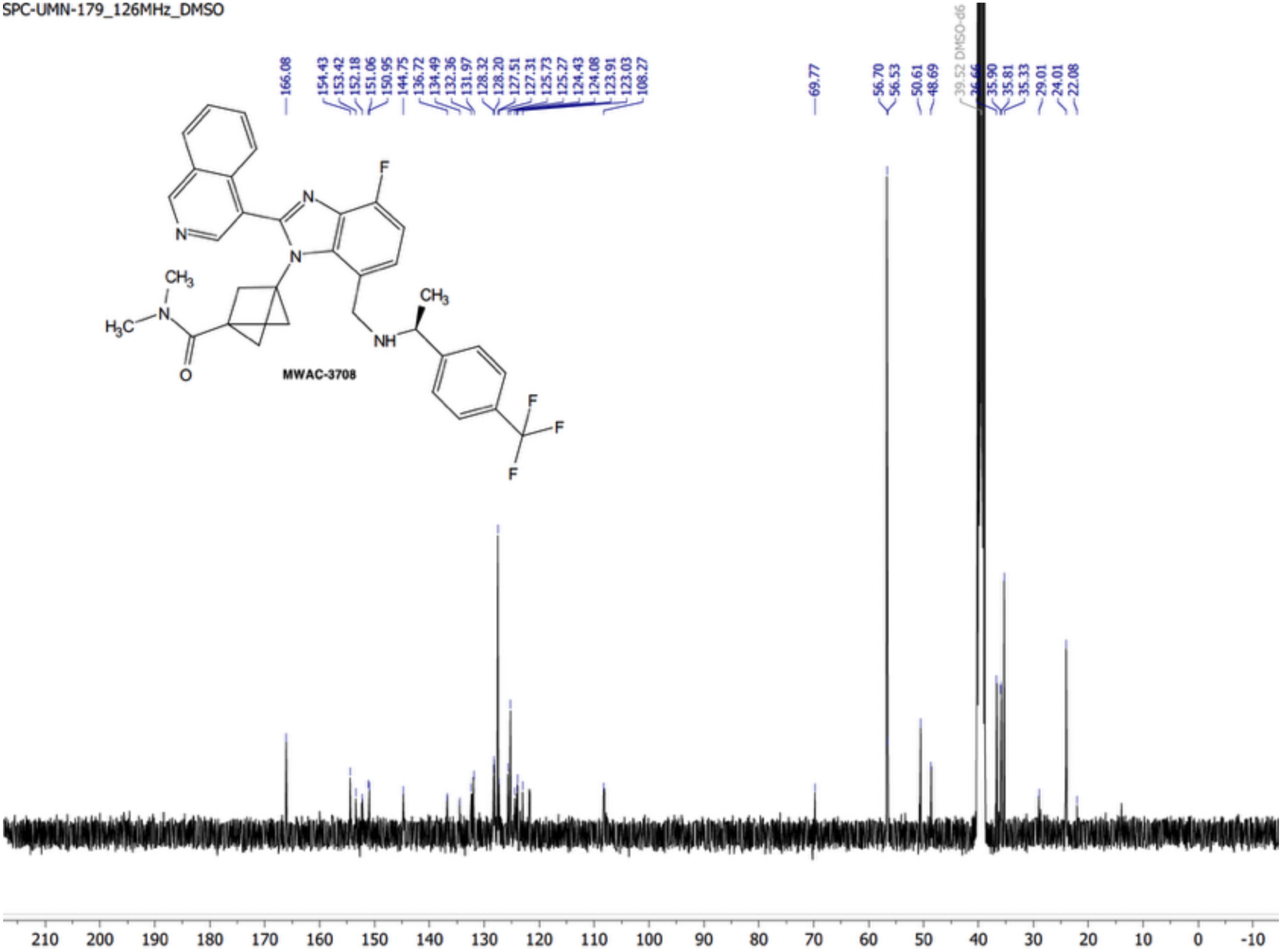

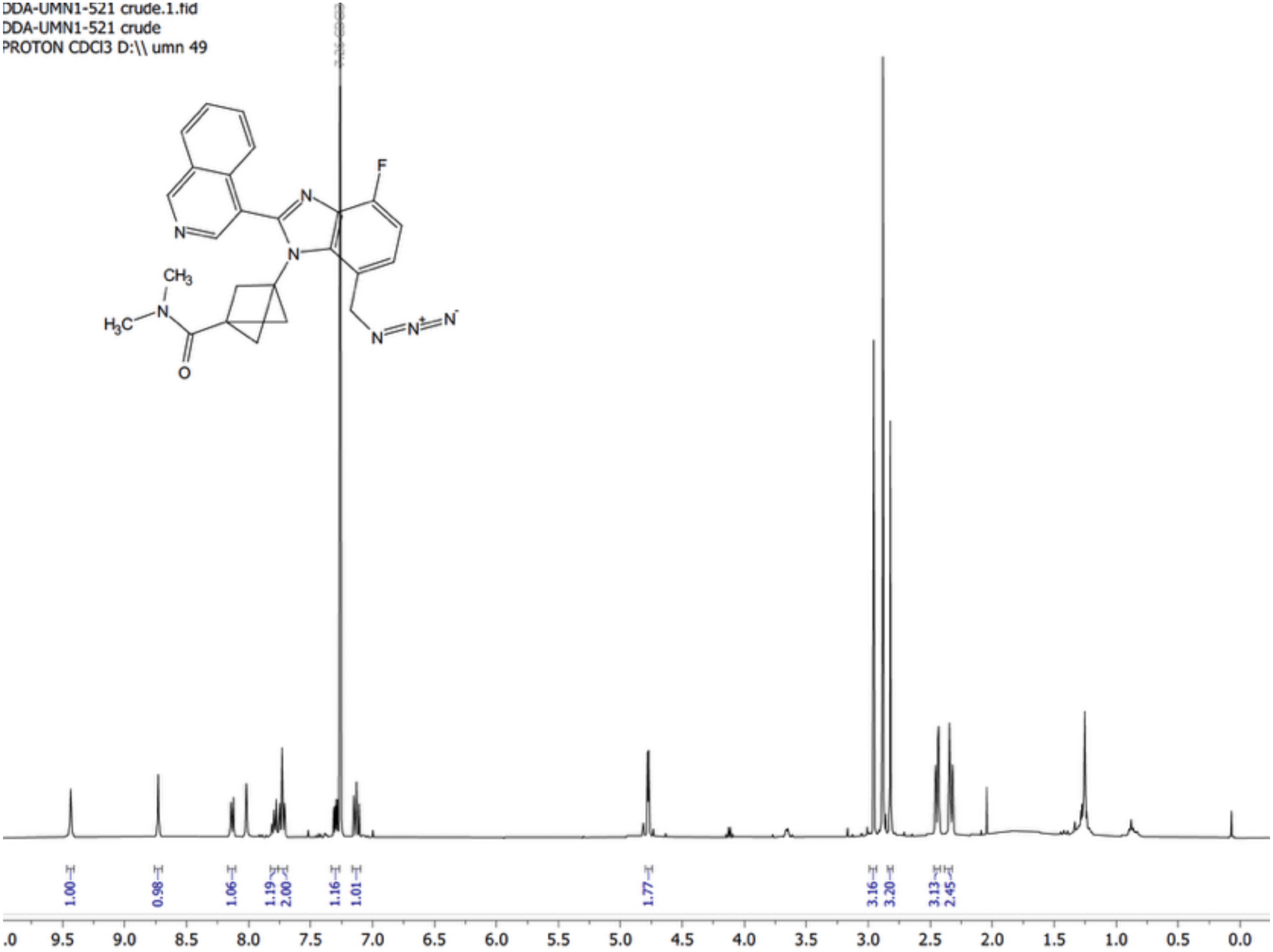

DDA-UMN1-521 crude.1.fid
DDA-UMN1-521 crude
PROTON CDCl3 D:\\ umn 49
7.26 CDCl3
F
N
N
N
$CH_3$
N
$H_3C$
O
N
$N^+$
$N^-$
1.00
0.98
1.06
1.19
2.00
1.16
1.01
1.77
3.16
3.20
3.13
2.45
.0 9.5 9.0 8.5 8.0 7.5 7.0 6.5 6.0 5.5 5.0 4.5 4.0 3.5 3.0 2.5 2.0 1.5 1.0 0.5 0.0

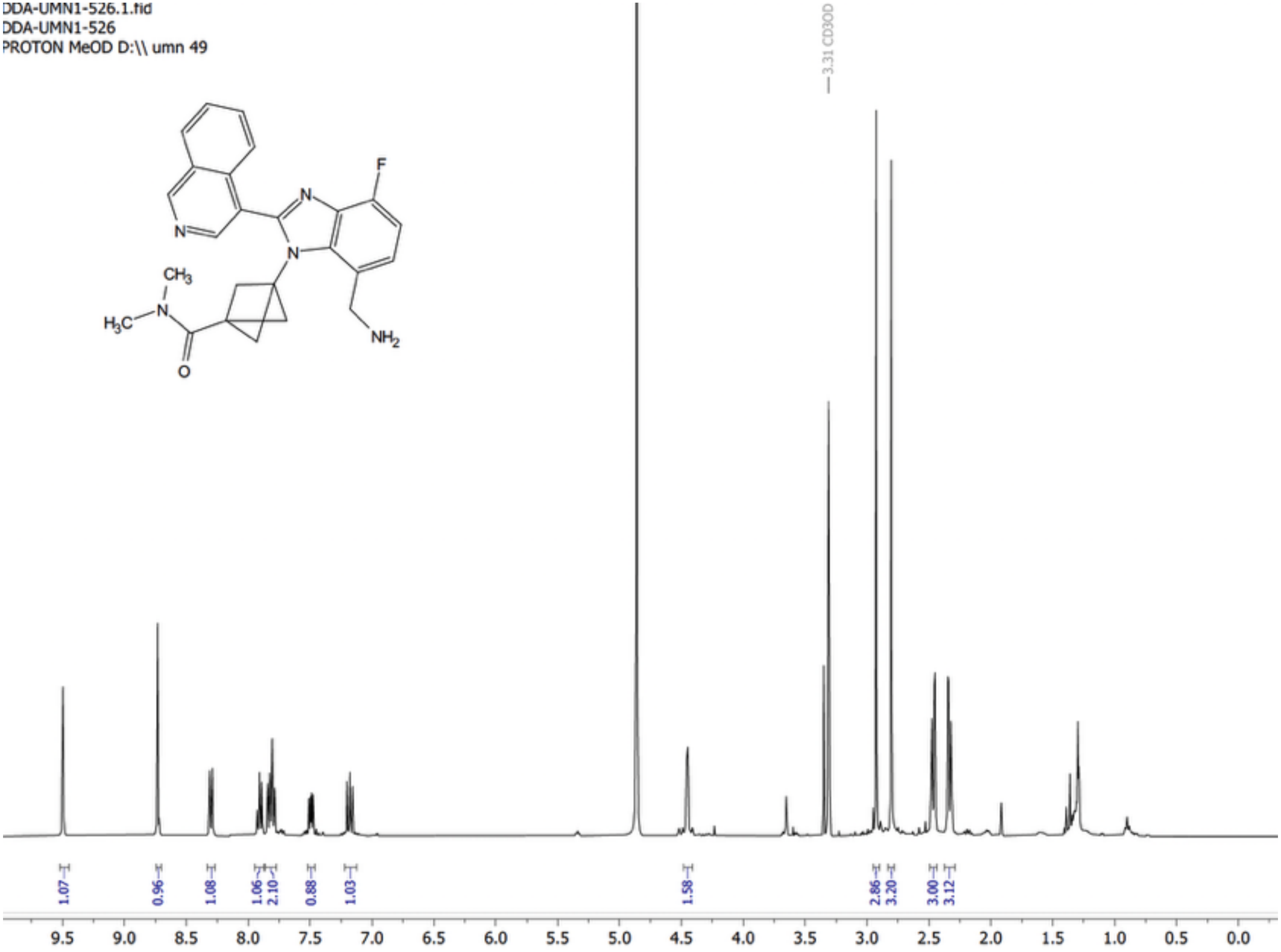

DDA-UMN1-526.1.fid
DDA-UMN1-526
PROTON MeOD D:\\ umn 49
3.31 CD3OD
F
N
N
N
$CH_3$
$H_3C$
N
O
$NH_2$
1.07
0.96
1.08
1.06
2.10
0.88
1.03
1.58
2.86
3.20
3.00
3.12
9.5 9.0 8.5 8.0 7.5 7.0 6.5 6.0 5.5 5.0 4.5 4.0 3.5 3.0 2.5 2.0 1.5 1.0 0.5 0.0

SPC-UMN-187_400MHz_DMSO

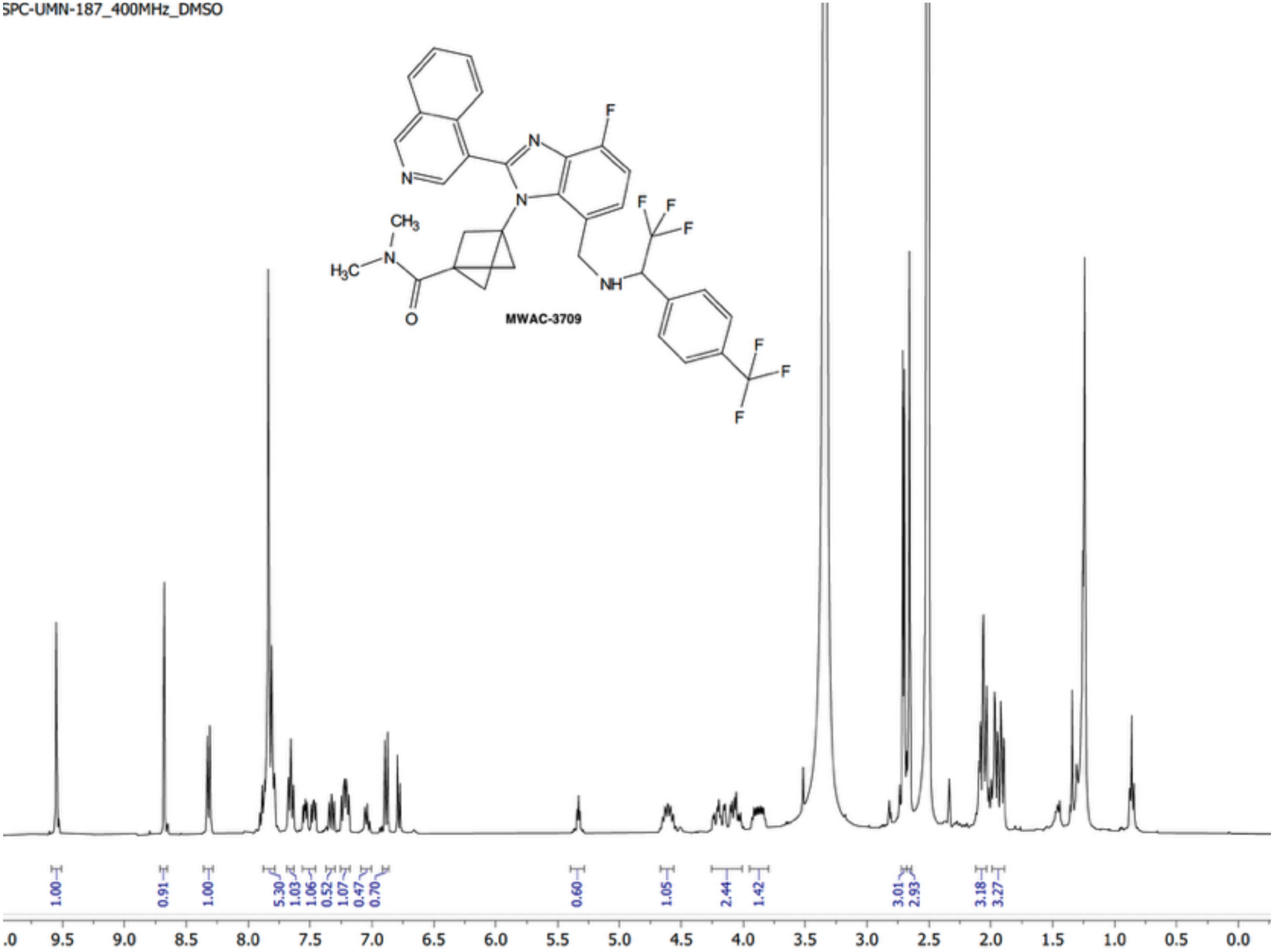

SPC-UMN-187_126MHz_DMSO

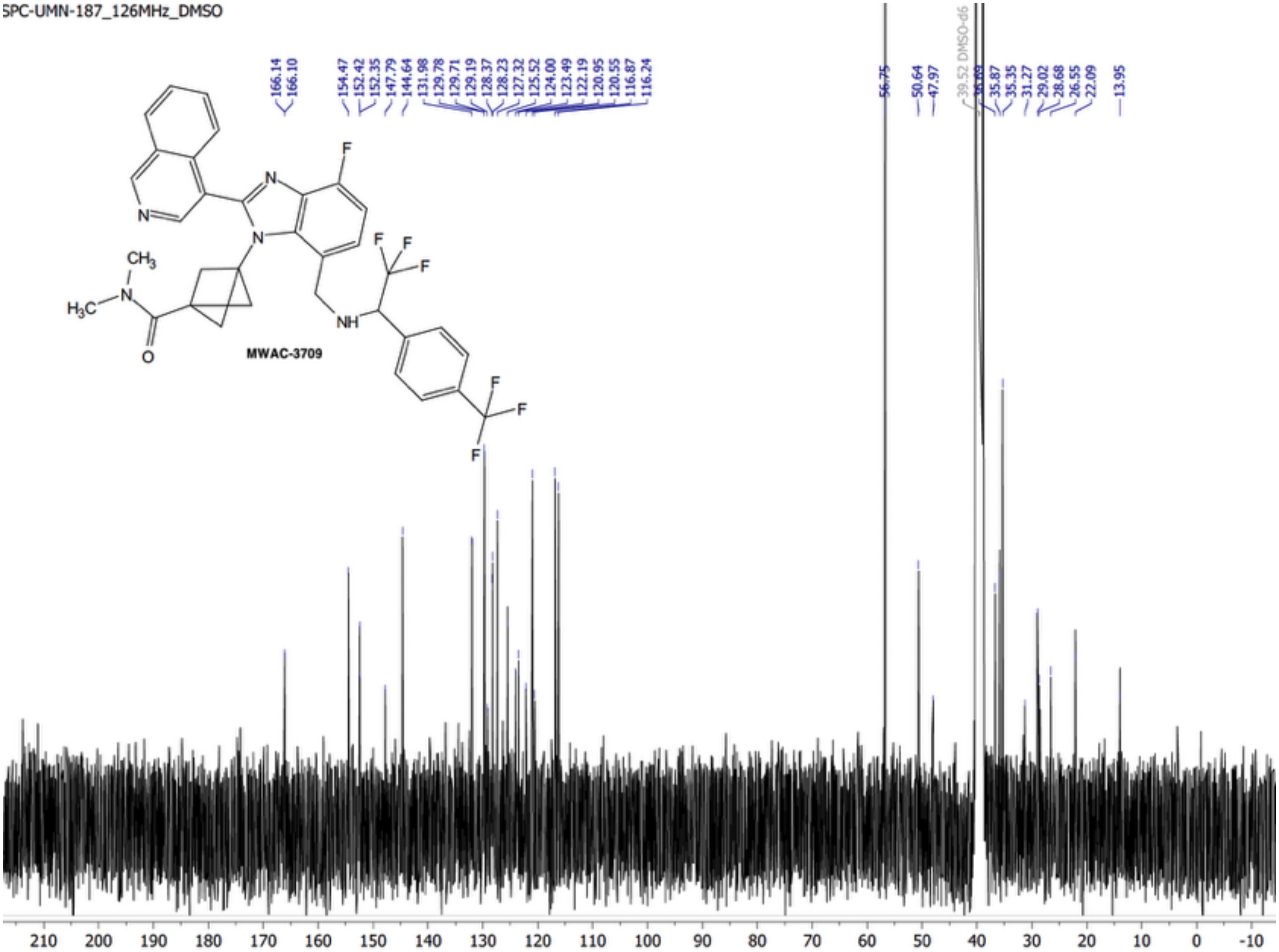

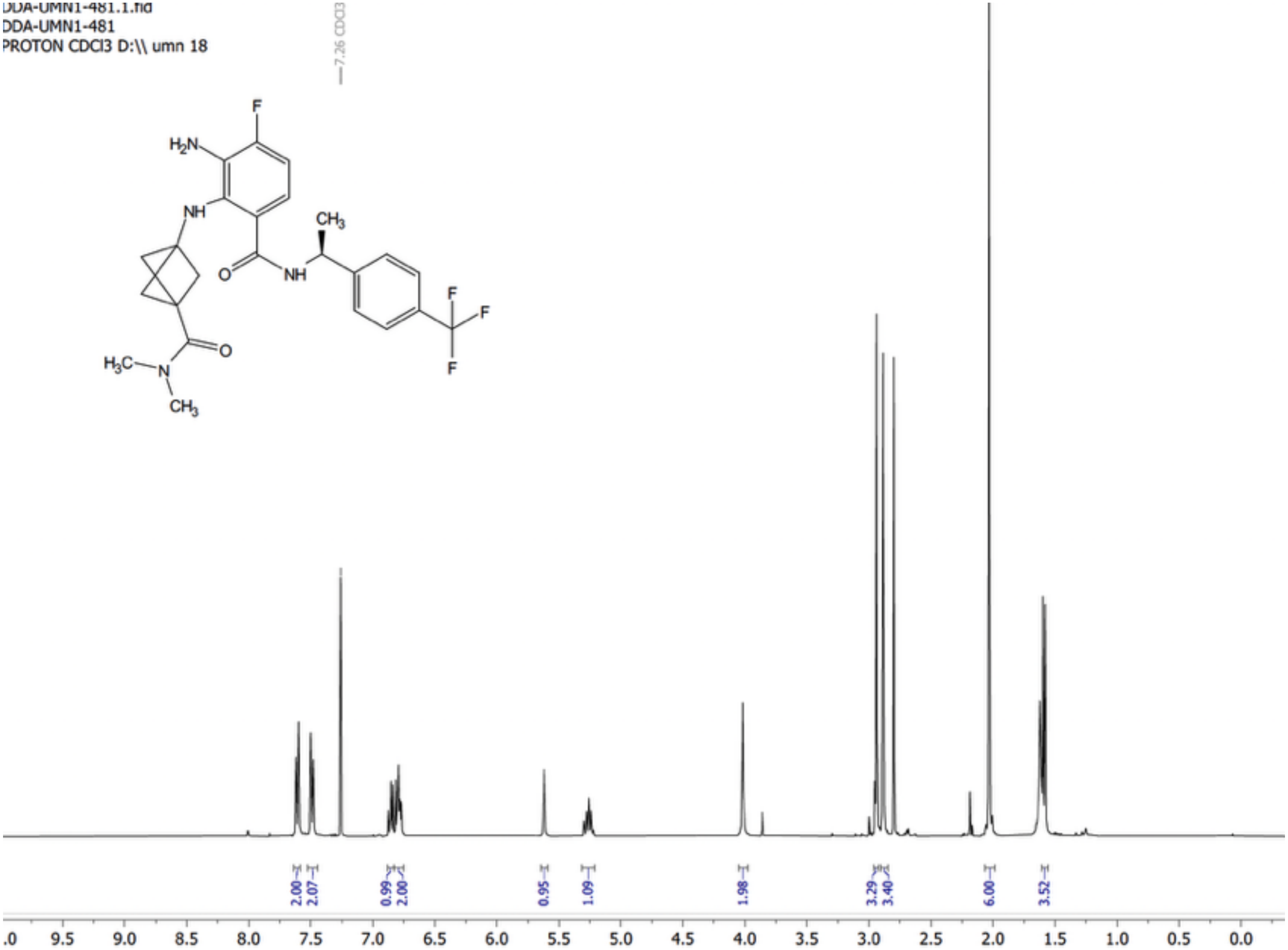

DDA-UMN1-481.1.fid
DDA-UMN1-481
PROTON CDCl3 D:\\ umn 18
7.26 CDCl3
F
$H_2N$
NH
$CH_3$
O
NH
F
F
F
O
$H_3C$
N
$CH_3$
2.00
2.07
0.99
2.00
0.95
1.09
1.98
3.29
3.40
6.00
3.52
.0 9.5 9.0 8.5 8.0 7.5 7.0 6.5 6.0 5.5 5.0 4.5 4.0 3.5 3.0 2.5 2.0 1.5 1.0 0.5 0.0

ddeodato.101.1.fid
group spc
DDA-UMN1-519 crude
_Proton_R CDCl3 /opt/topspin3.5pl6/ ddeodato 2

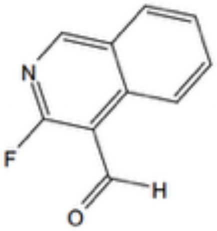


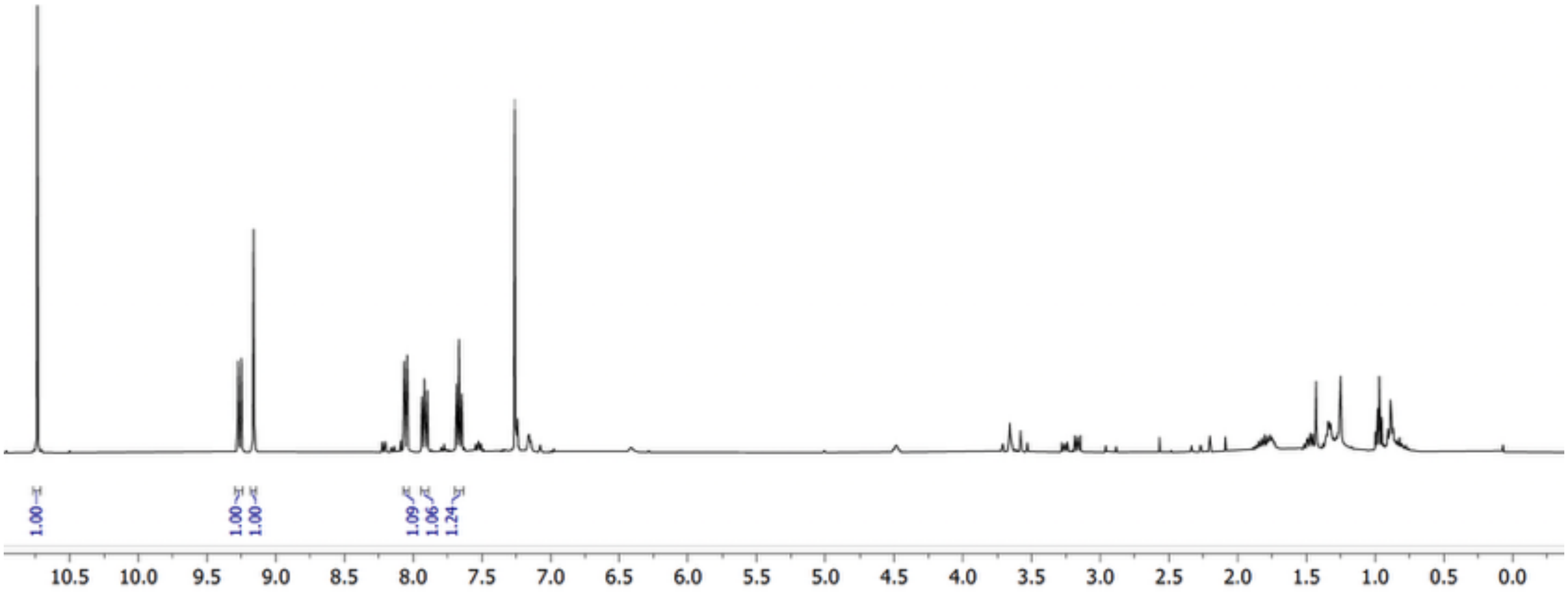

SPC-UMN-192_400MHz_DMSO

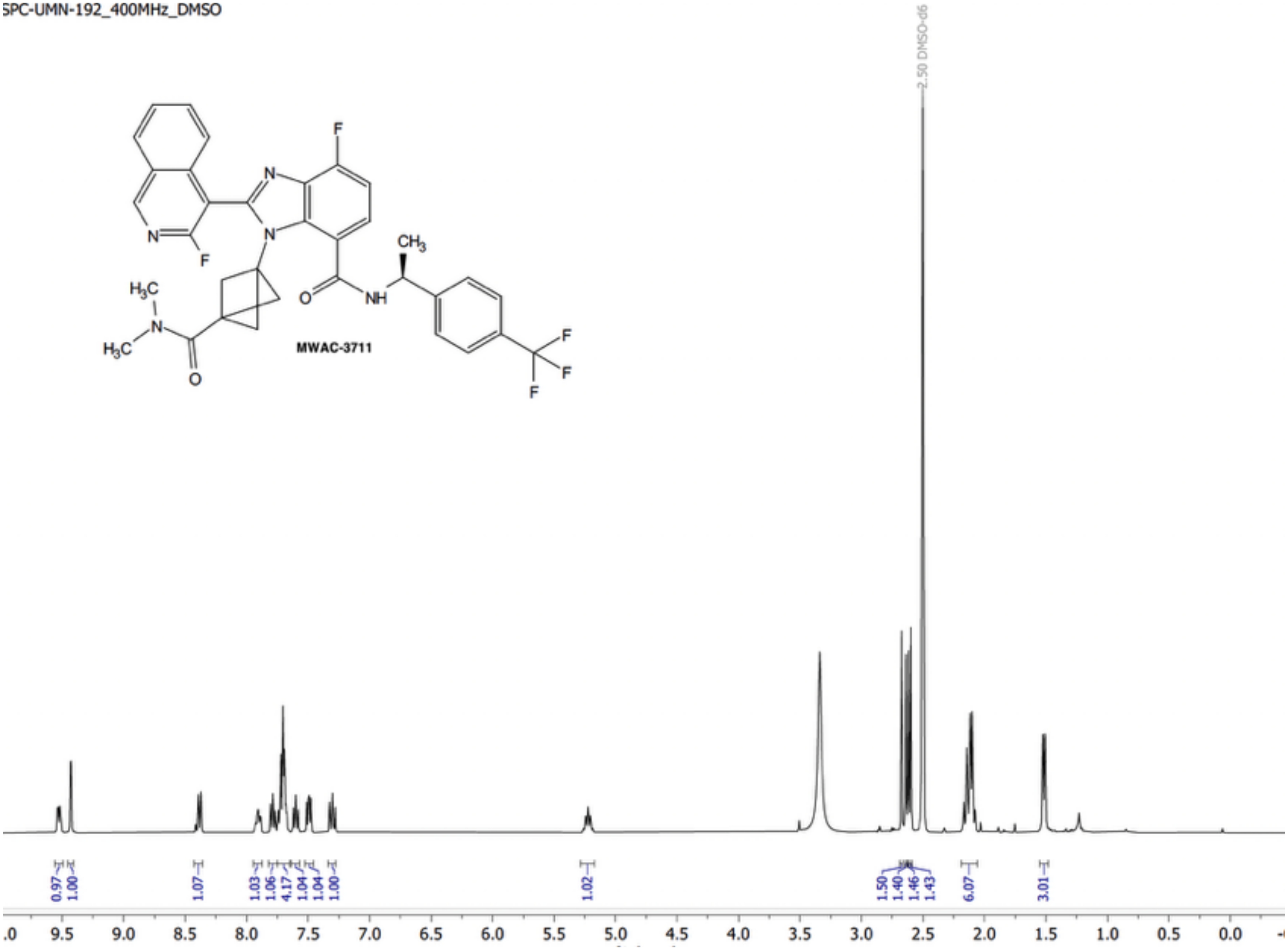

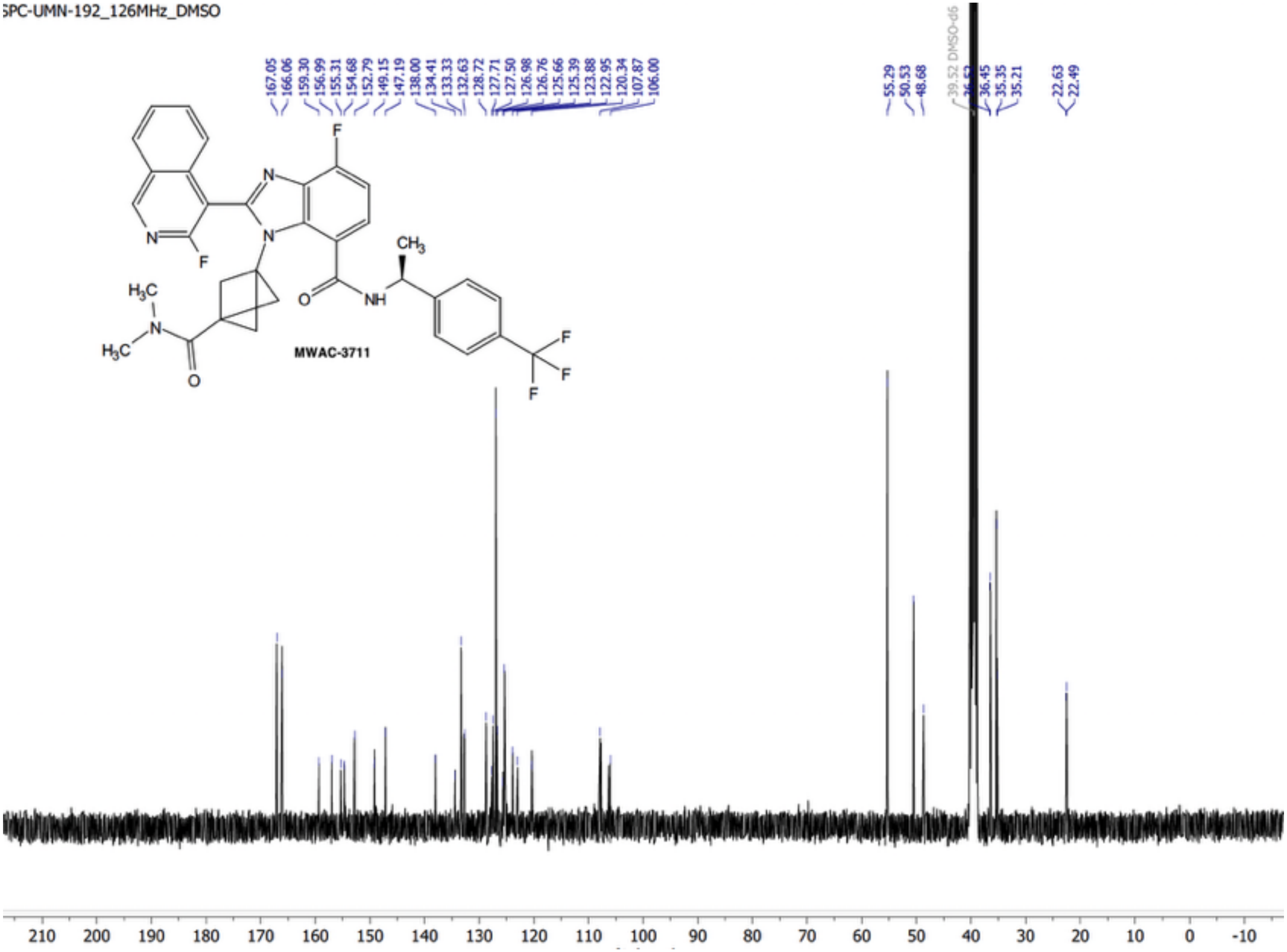

SPC-UMN-192_126MHz_DMSO
167.05
166.06
159.30
156.99
155.31
154.68
152.79
149.15
147.19
138.00
134.41
133.33
132.63
128.72
127.71
127.50
126.98
126.76
125.66
125.39
123.88
122.95
120.34
107.87
106.00
55.29
50.53
48.68
39.52 DMSO-d6
36.52
36.45
35.35
35.21
22.63
22.49
F
N
N
N
F
$CH_3$
O
NH
$H_3C$
N
$H_3C$
O
F
F
F
MWAC-3711
210 200 190 180 170 160 150 140 130 120 110 100 90 80 70 60 50 40 30 20 10 0 -10

DDA-UMN1-547+548.1.fid
DDA-UMN1-547+548
PROTON CDCl3 D:\\ umn 29

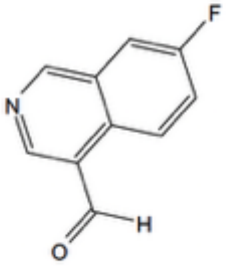


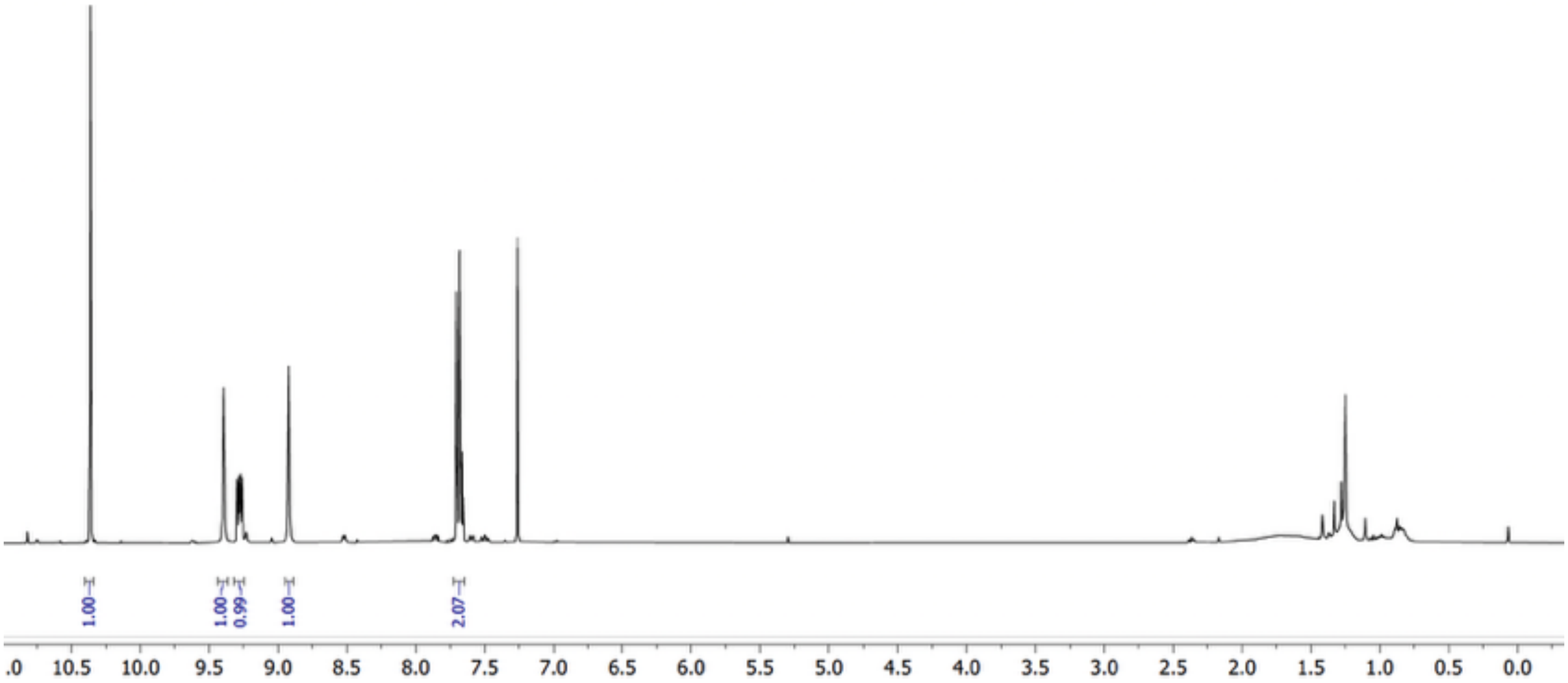

SPC-UMN-193_400MHz_DMSO

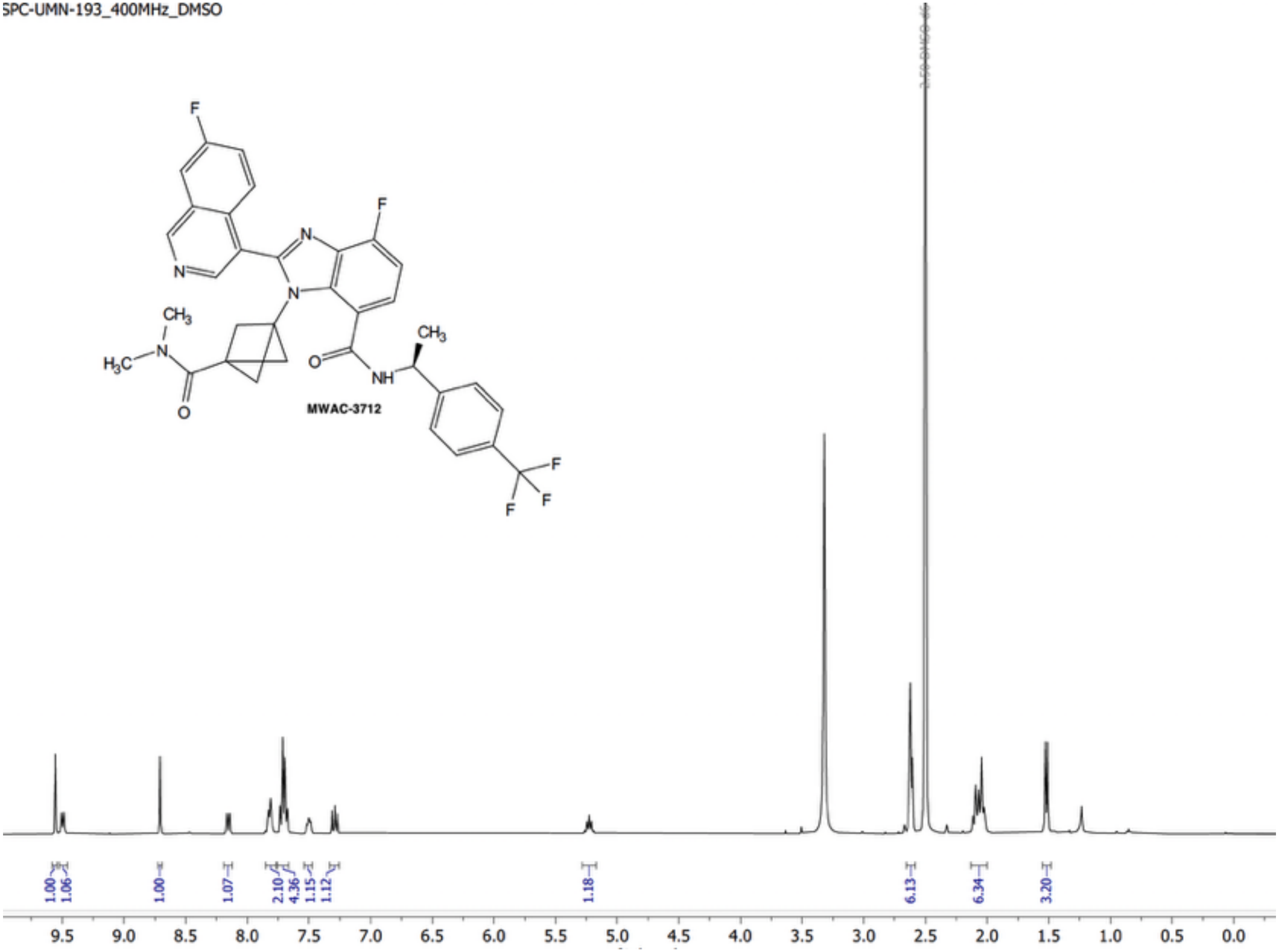

SPC-UMN-193_126MHz_DMSO

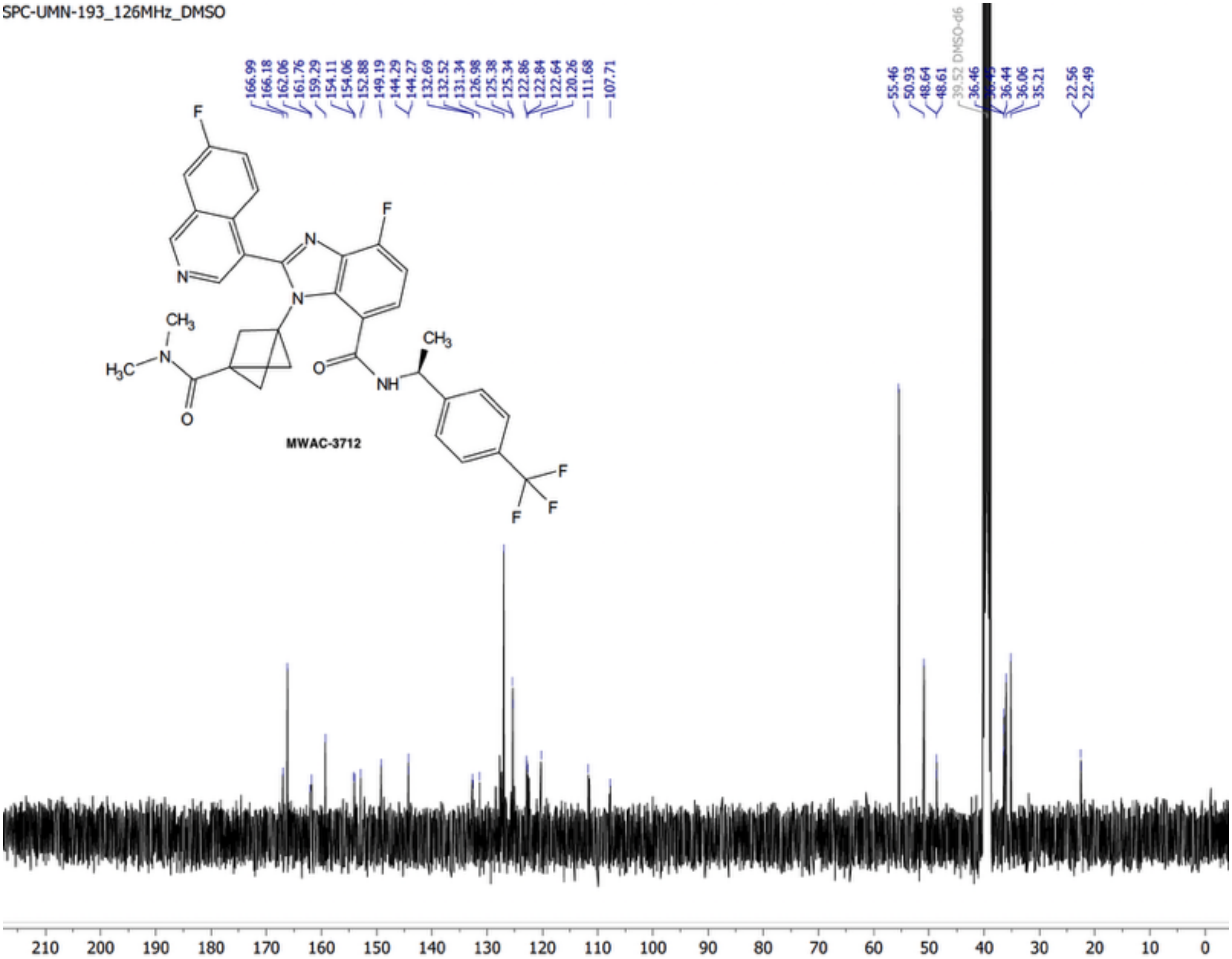

SPC-UMN-190_400MHz_DMSO

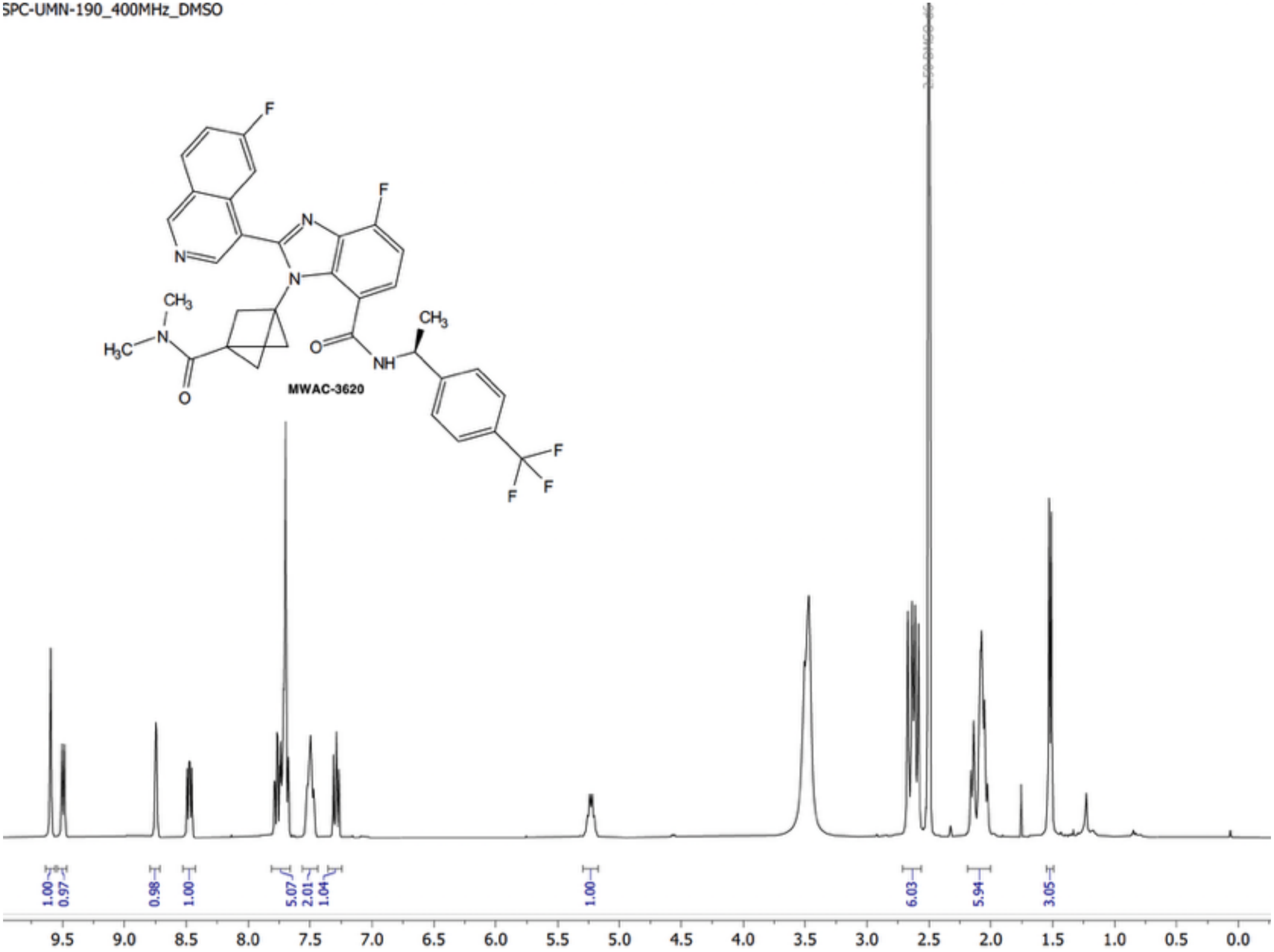

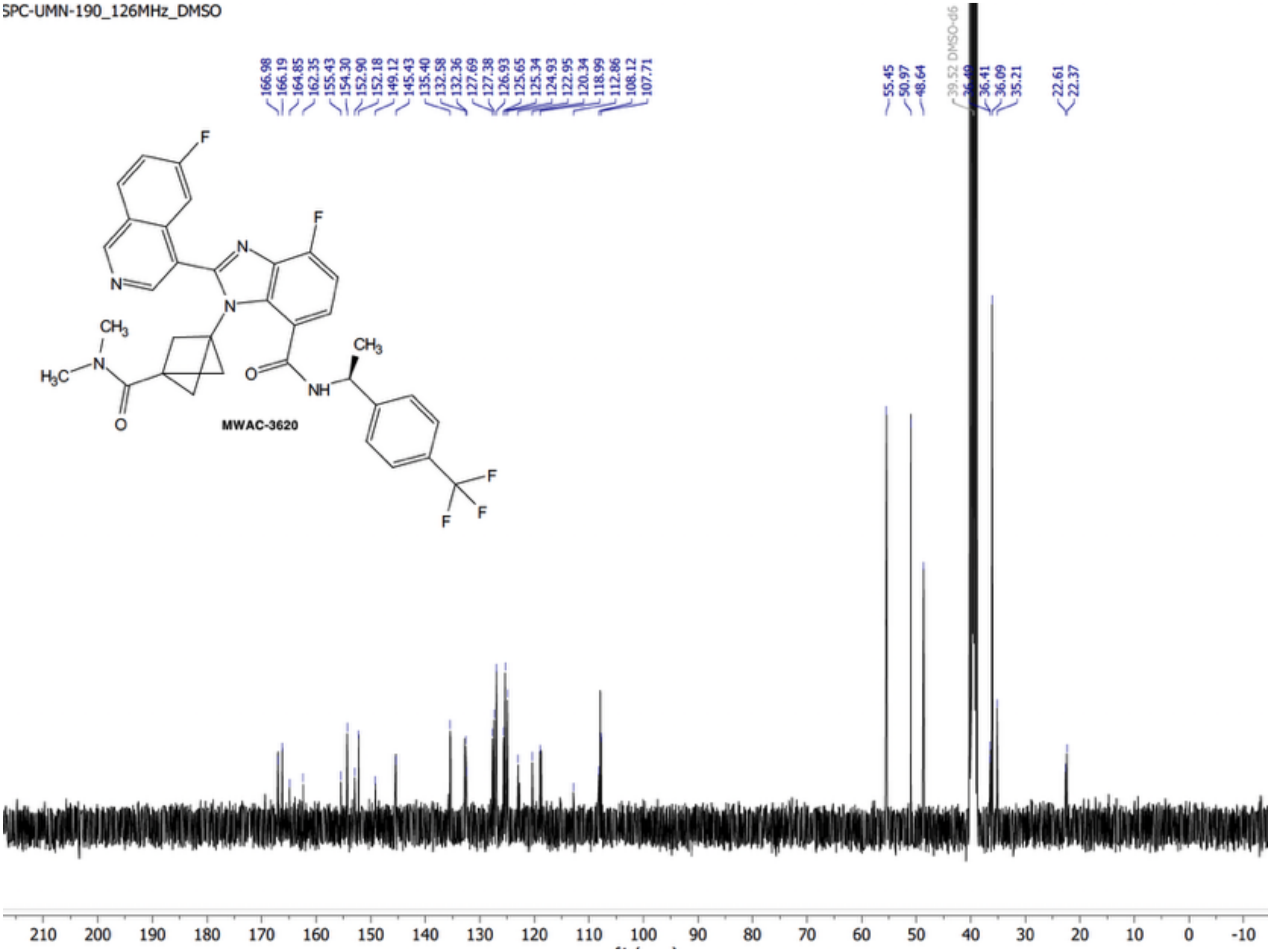

SPC-UMN-190_126MHz_DMSO
166.98
166.19
164.85
162.35
155.43
154.30
152.90
152.18
149.12
145.43
135.40
132.58
132.36
127.69
127.38
126.93
125.65
125.34
124.93
122.95
120.34
118.99
112.86
108.12
107.71
55.45
50.97
48.64
39.52 DMSO-d6
36.49
36.41
36.09
35.21
22.61
22.37
F
N
N
F
N
$CH_3$
N
$H_3C$
O
O
NH
$CH_3$
F
F
F
MWAC-3620
210 200 190 180 170 160 150 140 130 120 110 100 90 80 70 60 50 40 30 20 10 0 -10

DDA-UMN1-528.1.fid
DDA-UMN1-528
PROTON CDCl3 D:\\ umn 38

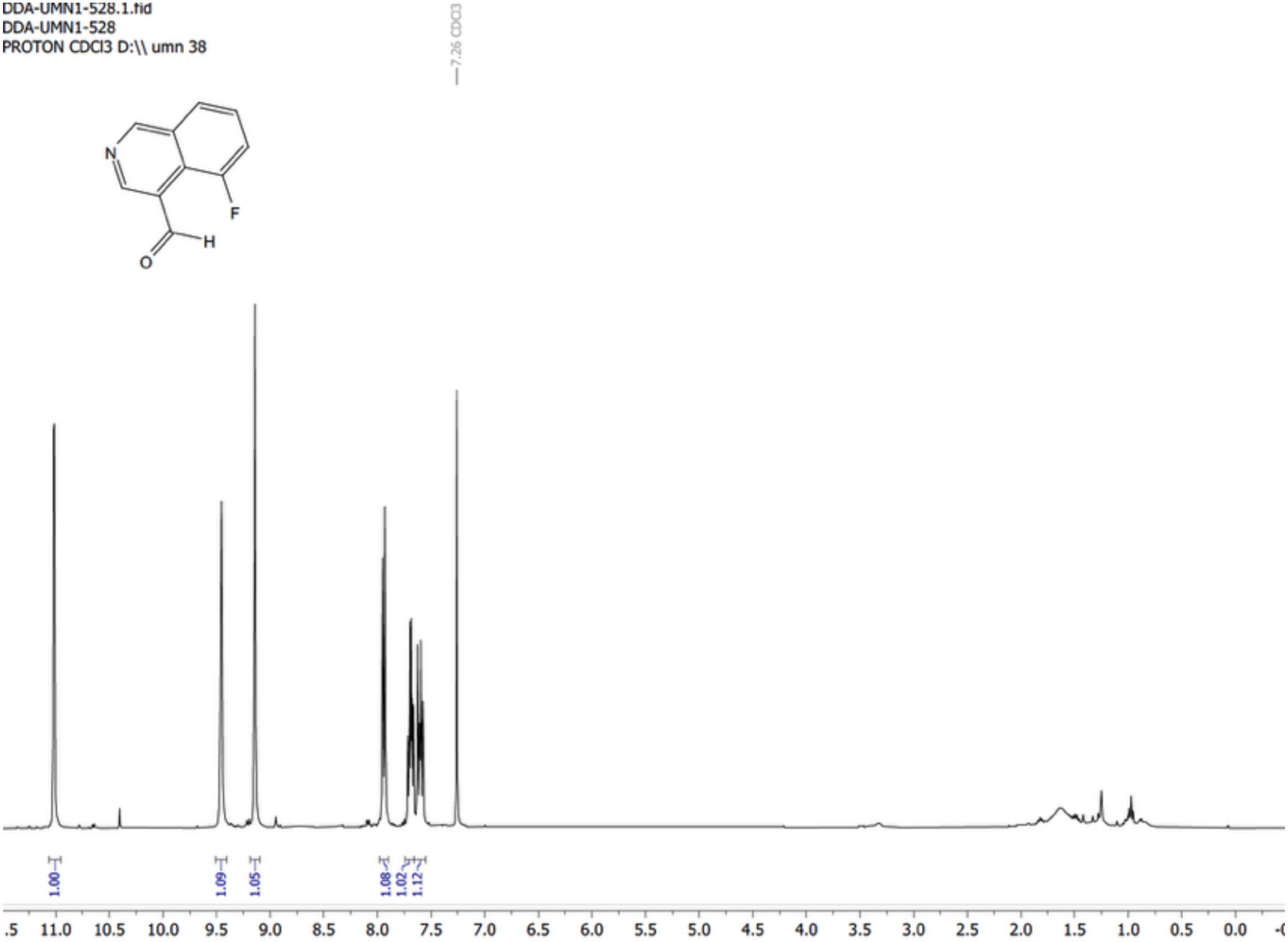

SPC-UMN-198_400MHz_DMSO

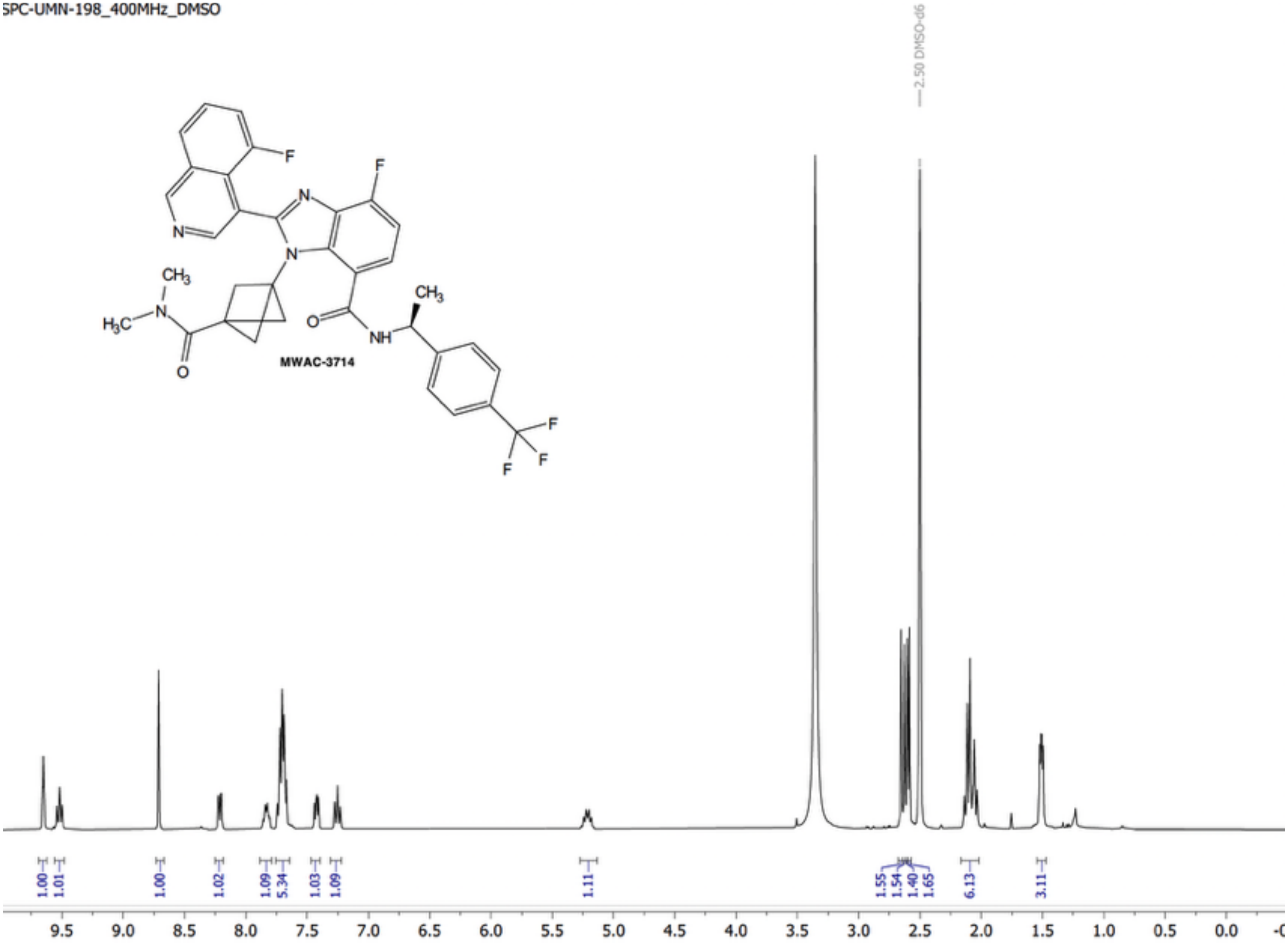

SPC-UMN-198_126MHz_DMSO

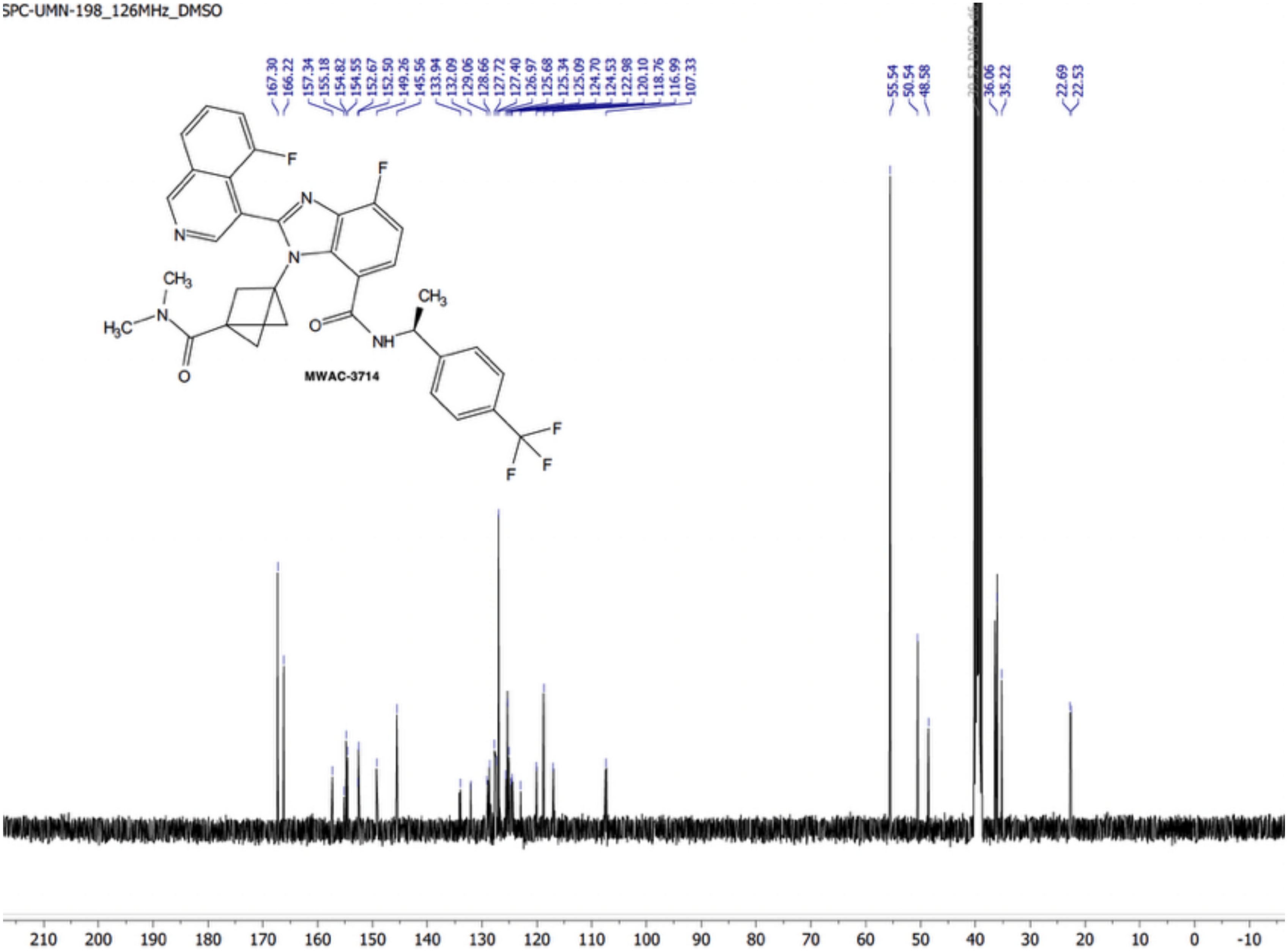

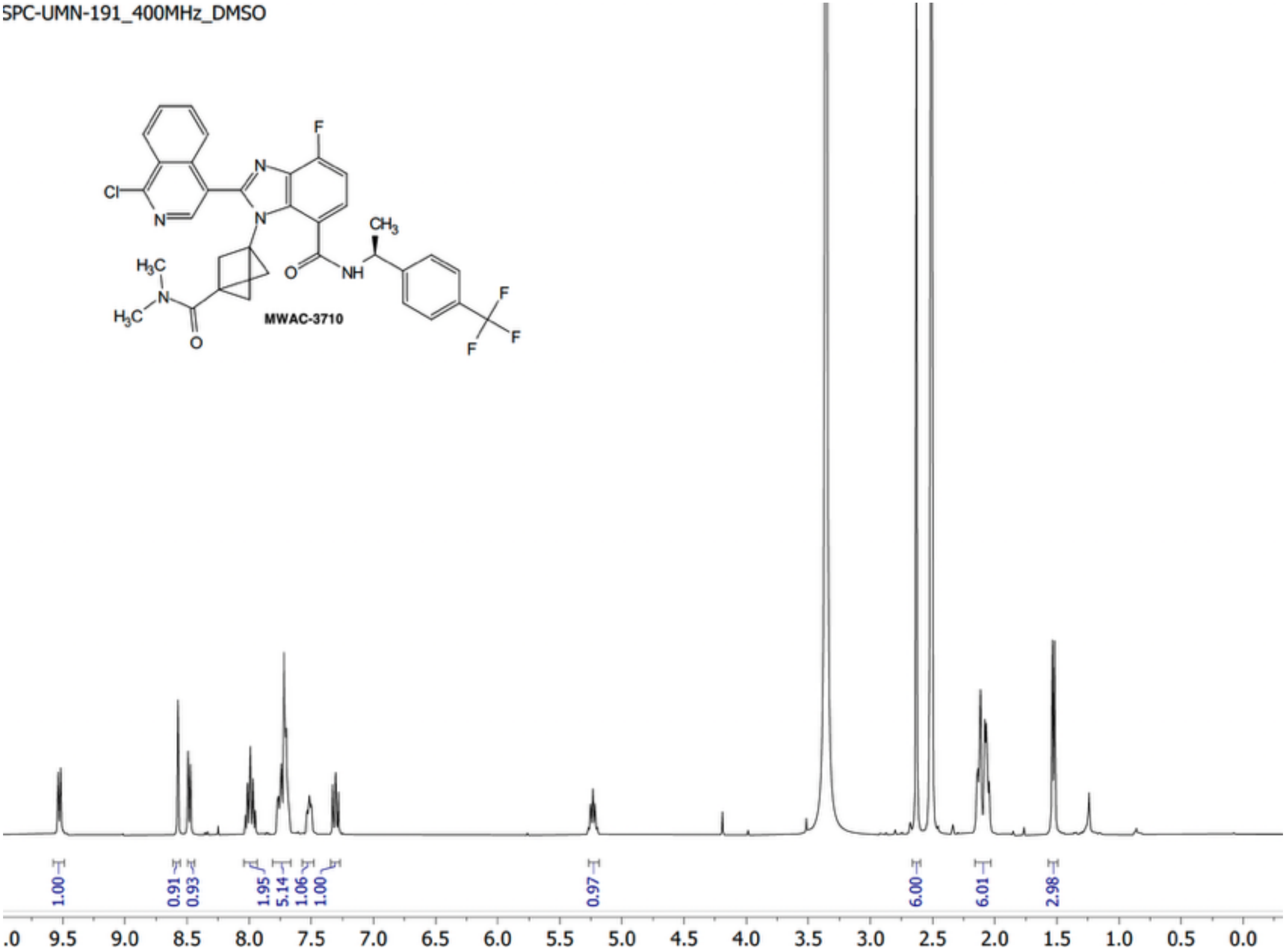

SPC-UMN-191_400MHz_DMSO
F
N
Cl
N
N
$CH_3$
O
NH
$H_3C$
N
$H_3C$
O
F
F
F
MWAC-3710
1.00
0.91
0.93
1.95
5.14
1.06
1.00
0.97
6.00
6.01
2.98
.0 9.5 9.0 8.5 8.0 7.5 7.0 6.5 6.0 5.5 5.0 4.5 4.0 3.5 3.0 2.5 2.0 1.5 1.0 0.5 0.0

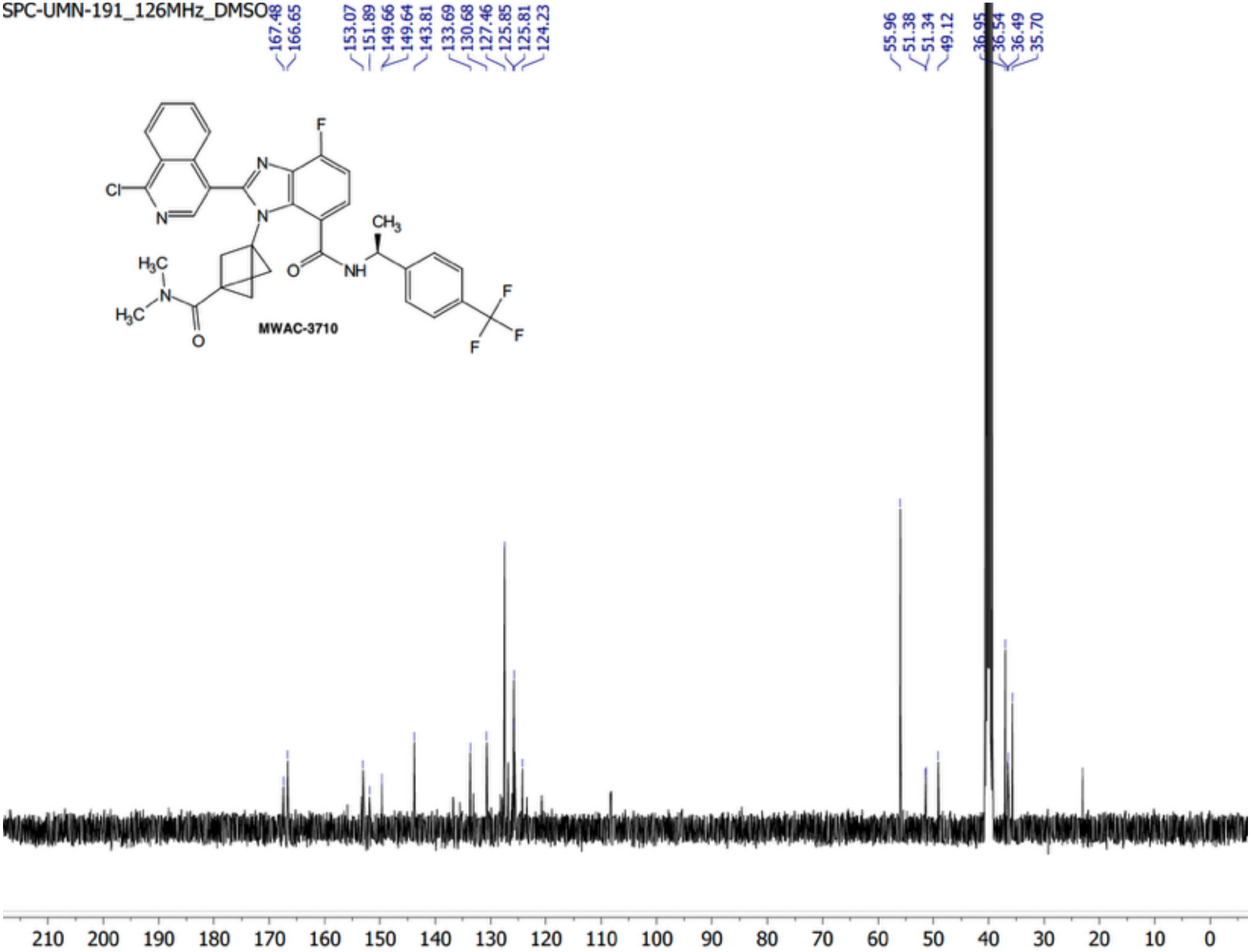

SPC-UMN-191_126MHz_DMSO
167.48
166.65
153.07
151.89
149.66
149.64
143.81
133.69
130.68
127.46
125.85
125.81
124.23
55.96
51.38
51.34
49.12
36.95
36.54
36.49
35.70
F
N
Cl
N
N
$CH_3$
$H_3C$
O
NH
N
$H_3C$
O
F
F
F
MWAC-3710
210 200 190 180 170 160 150 140 130 120 110 100 90 80 70 60 50 40 30 20 10 0

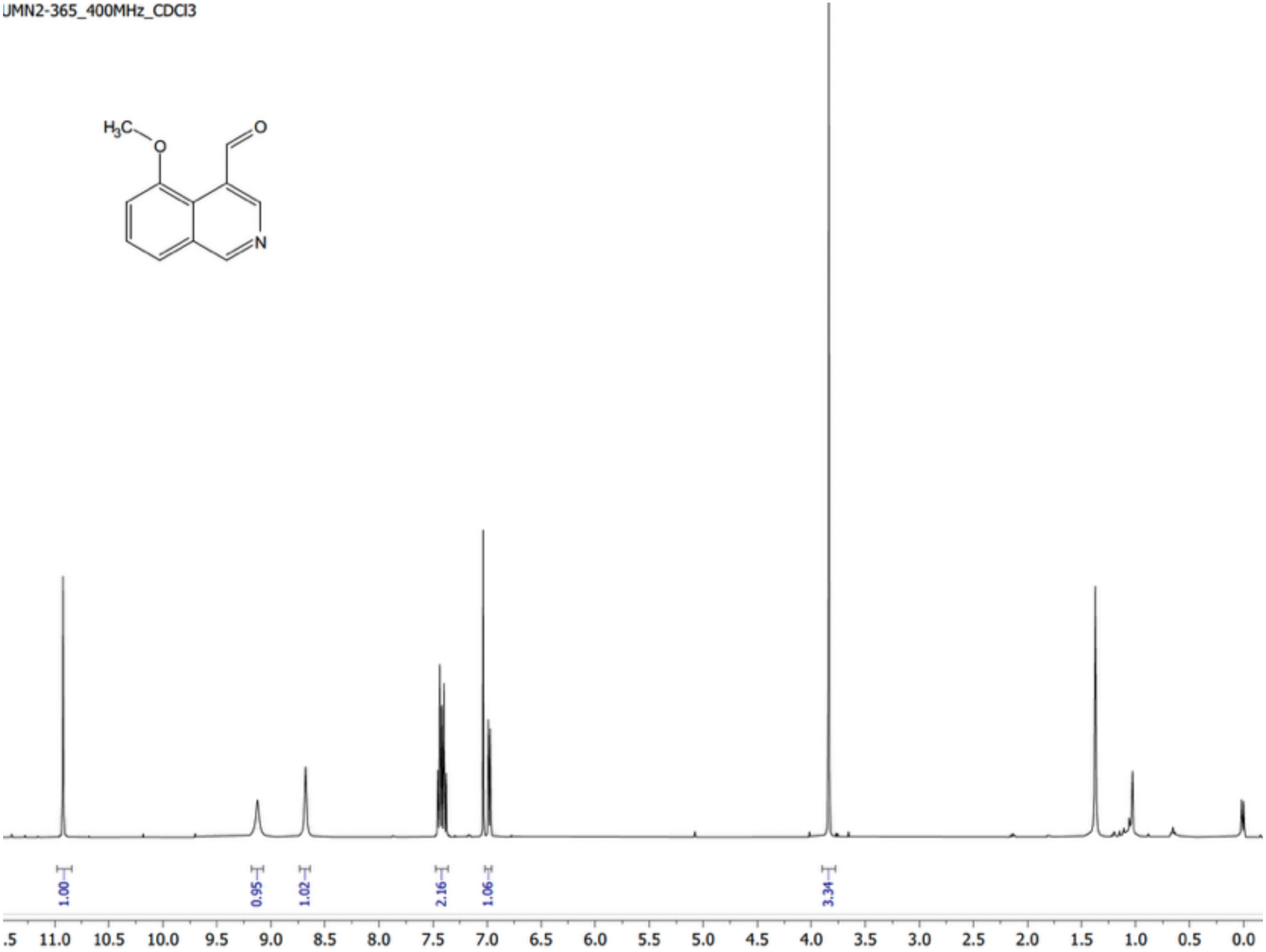

UMN2-365_400MHz_CDCl3
H3C
O
O
N
1.00
0.95
1.02
2.16
1.06
3.34
.5 11.0 10.5 10.0 9.5 9.0 8.5 8.0 7.5 7.0 6.5 6.0 5.5 5.0 4.5 4.0 3.5 3.0 2.5 2.0 1.5 1.0 0.5 0.0

SPC-UMN-177_DMSO_400MHz

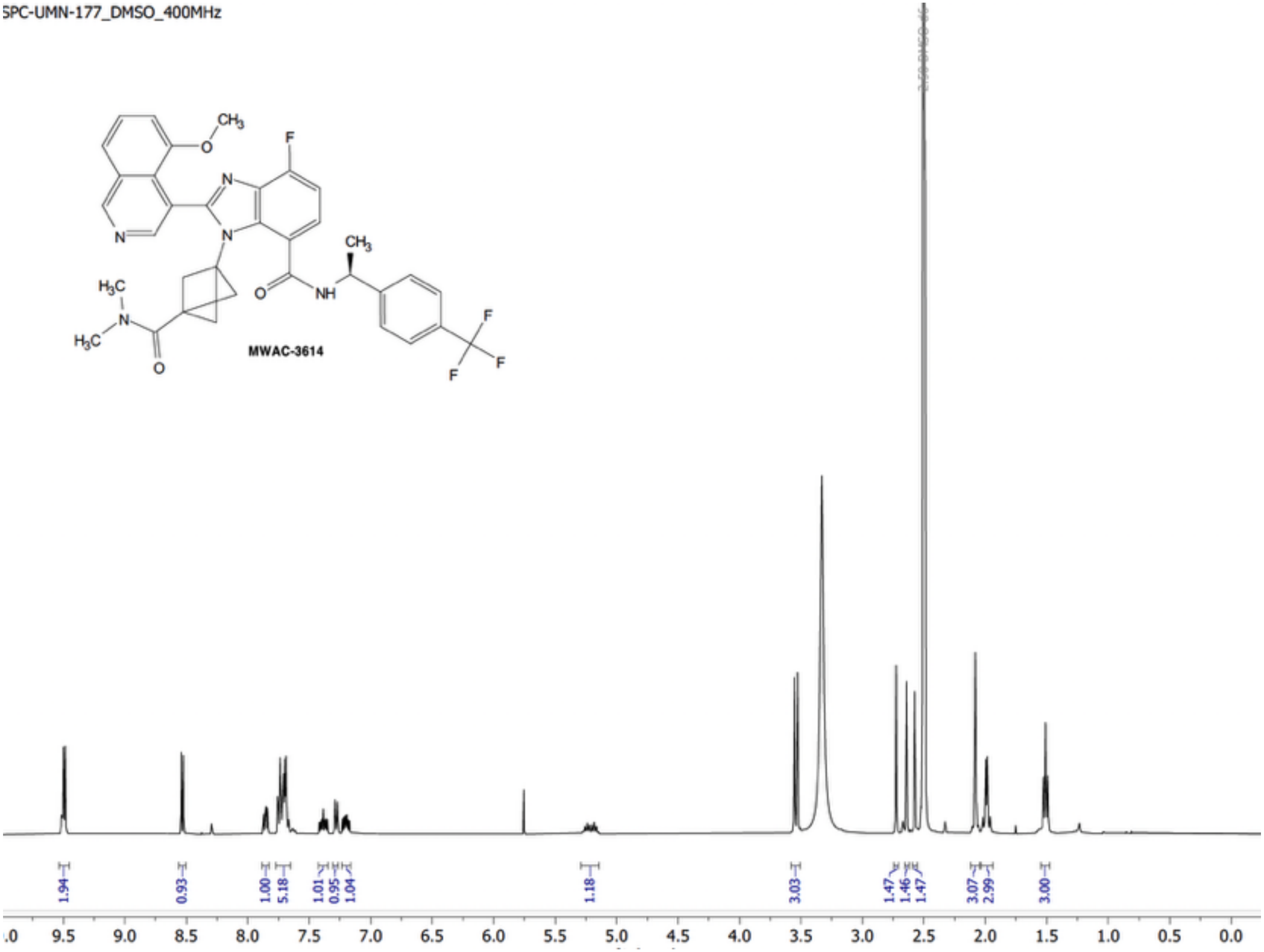

SPC-UMN-196_400MHz_DMSO

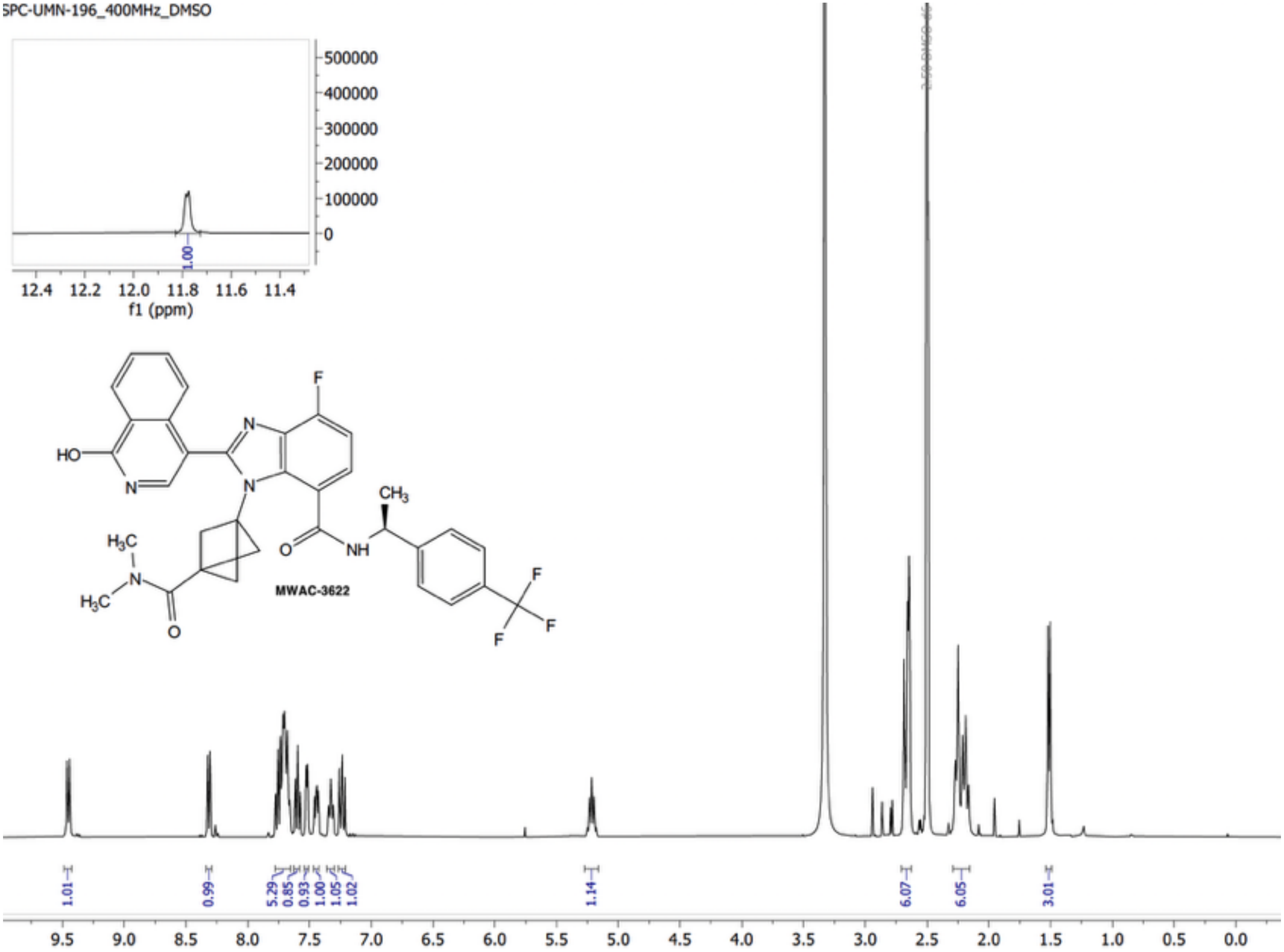

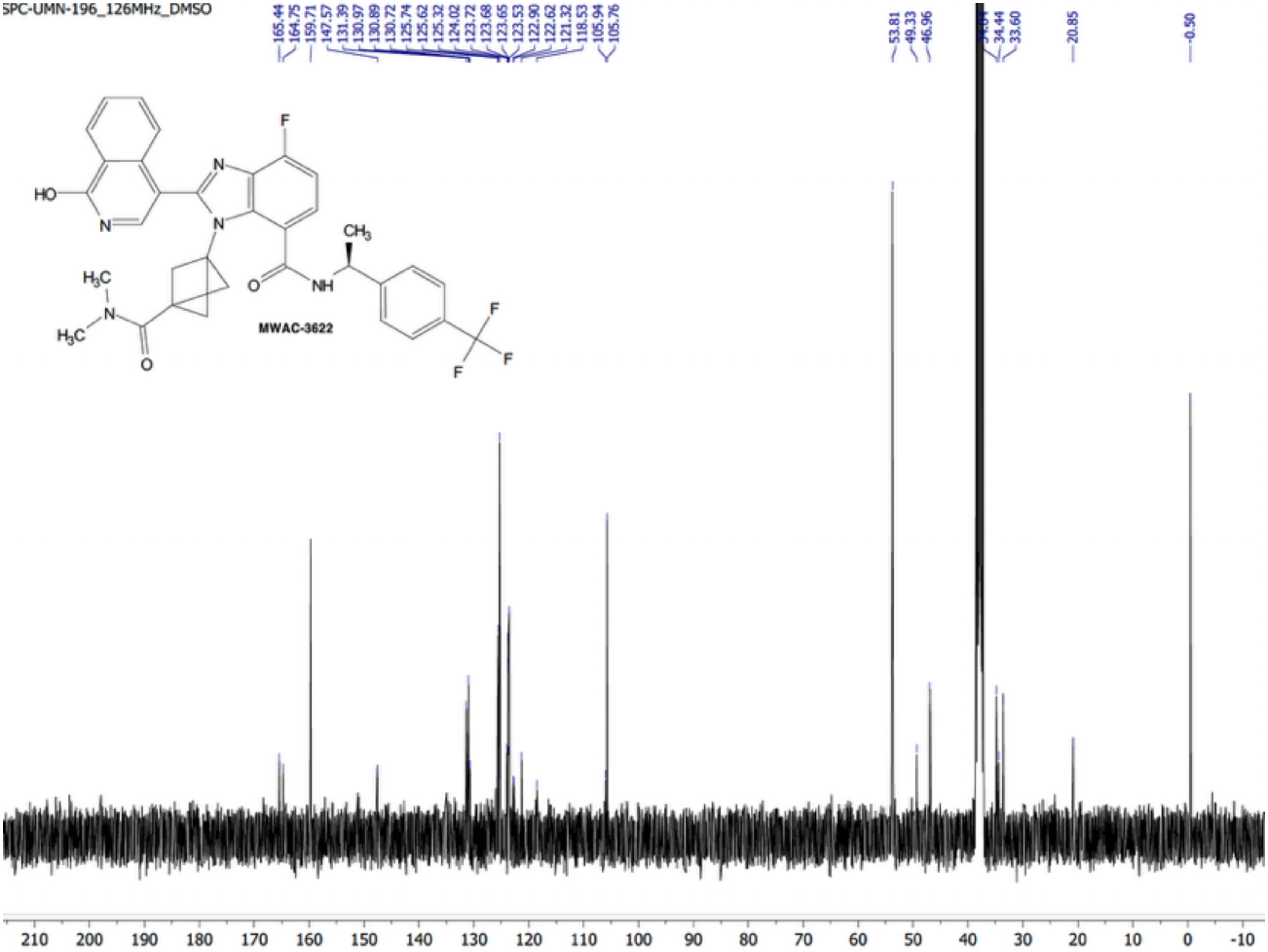

SPC-UMN-196_126MHz_DMSO
165.44
164.75
159.71
147.57
131.39
130.97
130.89
130.72
125.74
125.62
125.32
124.02
123.72
123.68
123.65
123.53
122.90
122.62
121.32
118.53
105.94
105.76
53.81
49.33
46.96
34.84
34.44
33.60
20.85
-0.50
F
N
HO
N
N
$CH_3$
O
NH
$H_3C$
N
$H_3C$
O
F
F
F
MWAC-3622
210 200 190 180 170 160 150 140 130 120 110 100 90 80 70 60 50 40 30 20 10 0 -10

DDA-UMN1-444 crude.1.fid
DDA-UMN1-444 crude
PROTON CDCl3 D:\\ umn 18

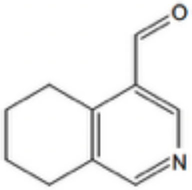


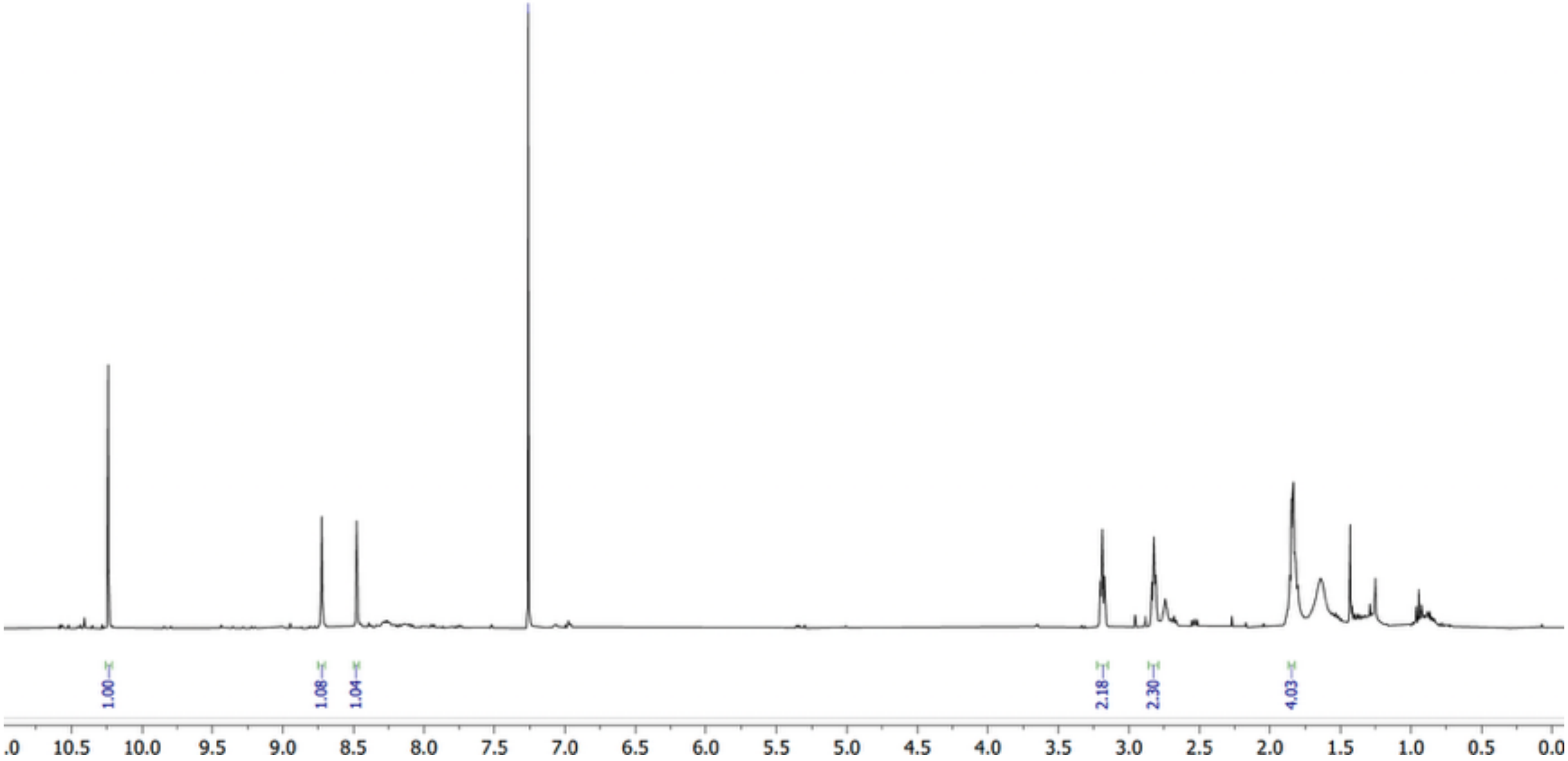

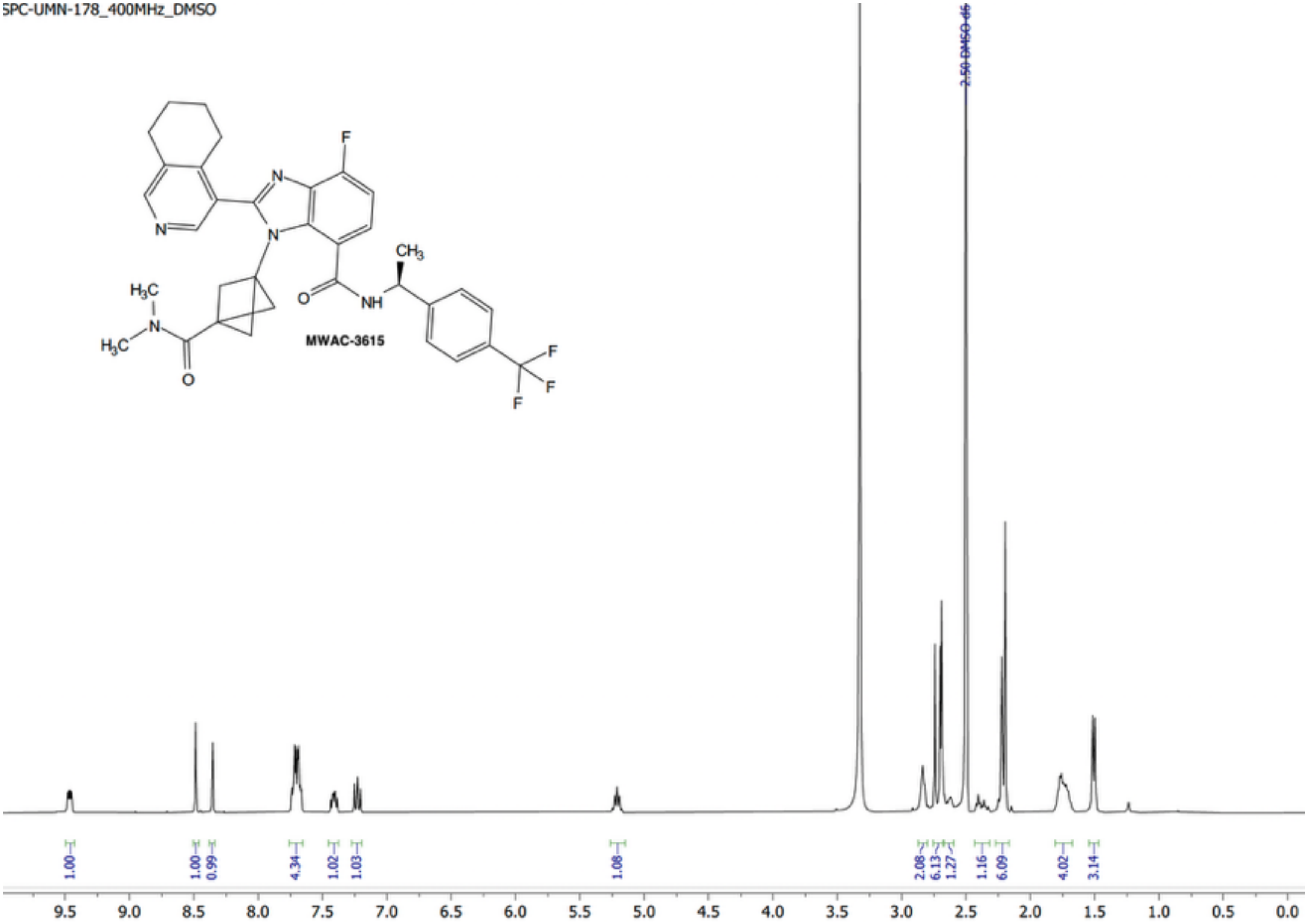

SPC-UMN-178_400MHz_DMSO
F
N
N
N
$CH_3$
O
NH
$H_3C$
N
$H_3C$
O
F
F
F
MWAC-3615
2.50 DMSO-d6
1.00
1.00
0.99
4.34
1.02
1.03
1.08
2.08
6.13
1.27
1.16
6.09
4.02
3.14
9.5 9.0 8.5 8.0 7.5 7.0 6.5 6.0 5.5 5.0 4.5 4.0 3.5 3.0 2.5 2.0 1.5 1.0 0.5 0.0

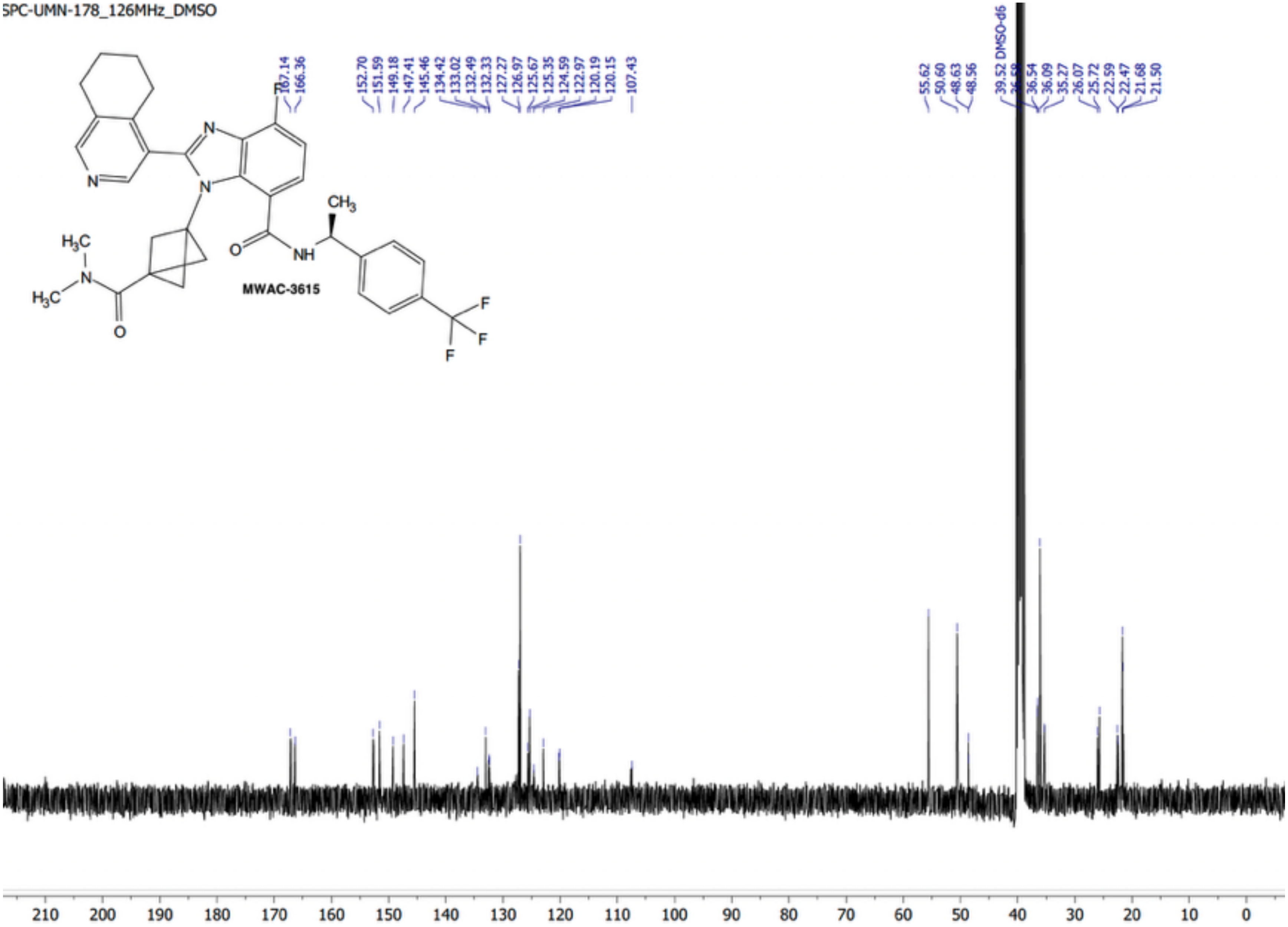

SPC-UMN-178_126MHz_DMSO
167.14
166.36
152.70
151.59
149.18
147.41
145.46
134.42
133.02
132.49
132.33
127.27
126.97
125.67
125.35
124.59
122.97
120.19
120.15
107.43
55.62
50.60
48.63
48.56
39.52 DMSO-d6
36.58
36.54
36.09
35.27
26.07
25.72
22.59
22.47
21.68
21.50
F
N
N
N
$CH_3$
O
NH
$H_3C$
N
$H_3C$
O
F
F
F
MWAC-3615
210 200 190 180 170 160 150 140 130 120 110 100 90 80 70 60 50 40 30 20 10 0

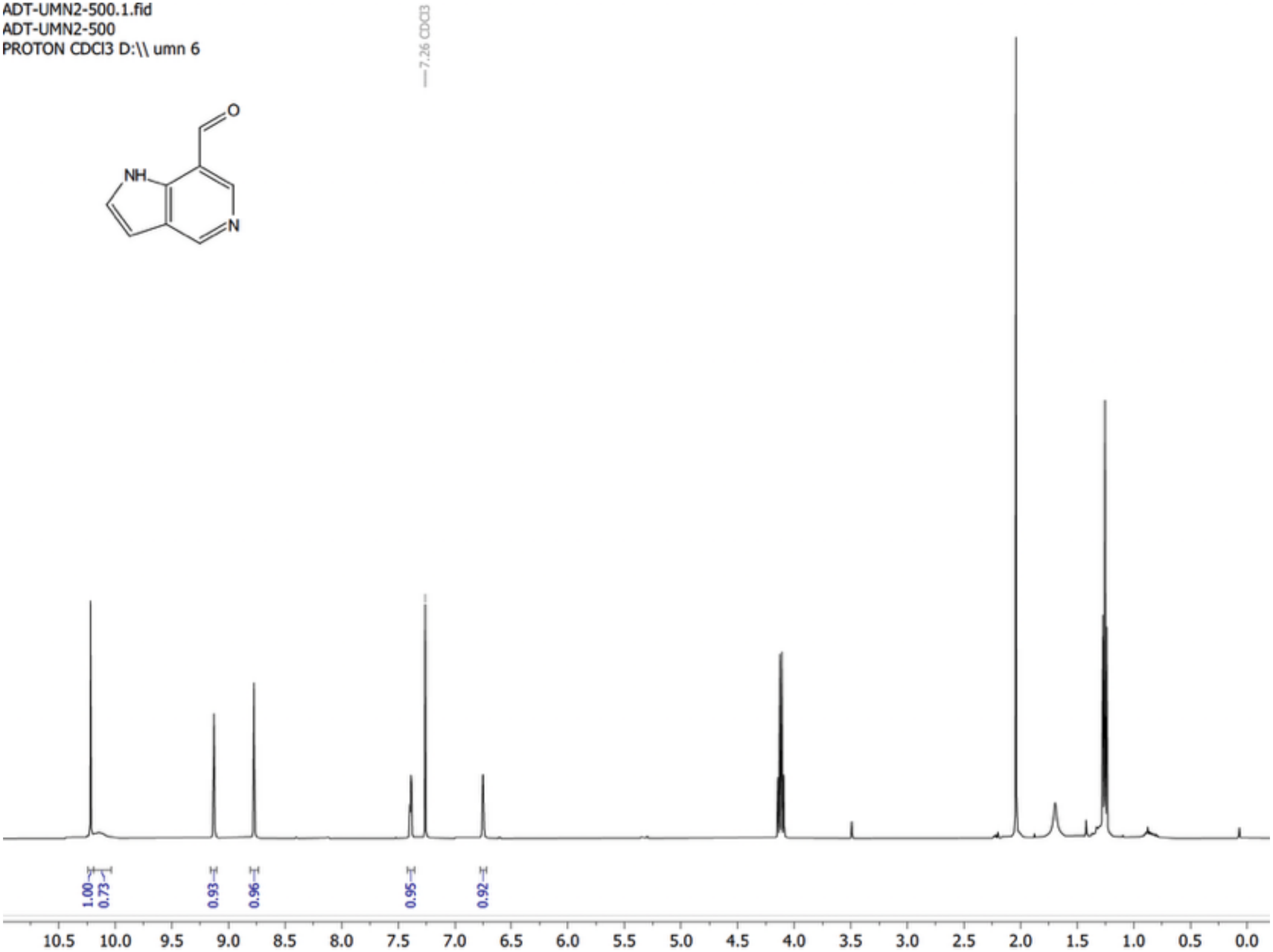

ADT-UMN2-500.1.fid
ADT-UMN2-500
PROTON CDCl3 D:\\ umn 6
7.26 CDCl3
O
NH
N
1.00
0.73
0.93
0.96
0.95
0.92
10.5 10.0 9.5 9.0 8.5 8.0 7.5 7.0 6.5 6.0 5.5 5.0 4.5 4.0 3.5 3.0 2.5 2.0 1.5 1.0 0.5 0.0

SPC-UMN-209_400MHz_DMSO

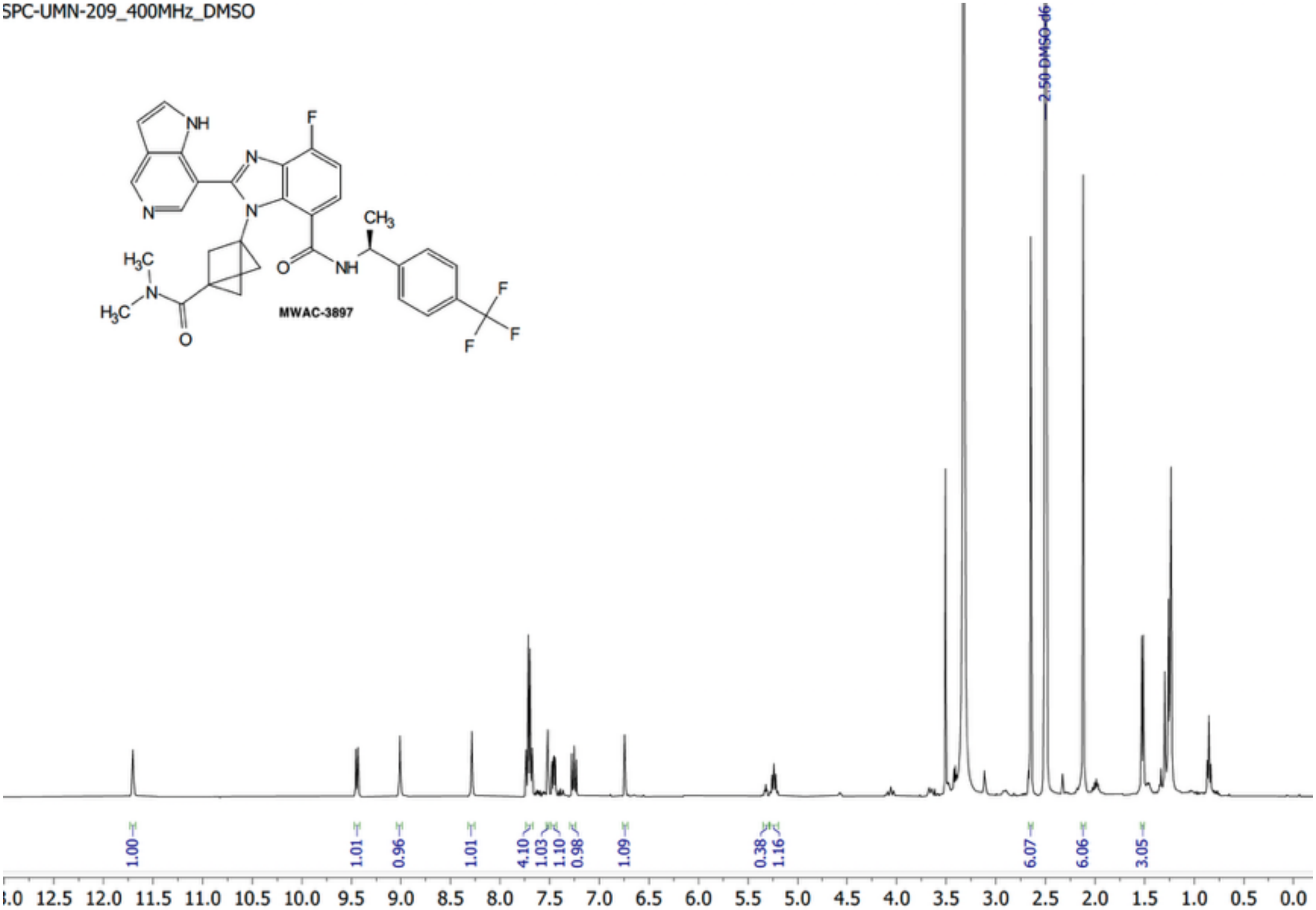

DDA-UMN1-919.1.fid
DDA-UMN1-919
PROTON CDCl3 D:\\ umn 20

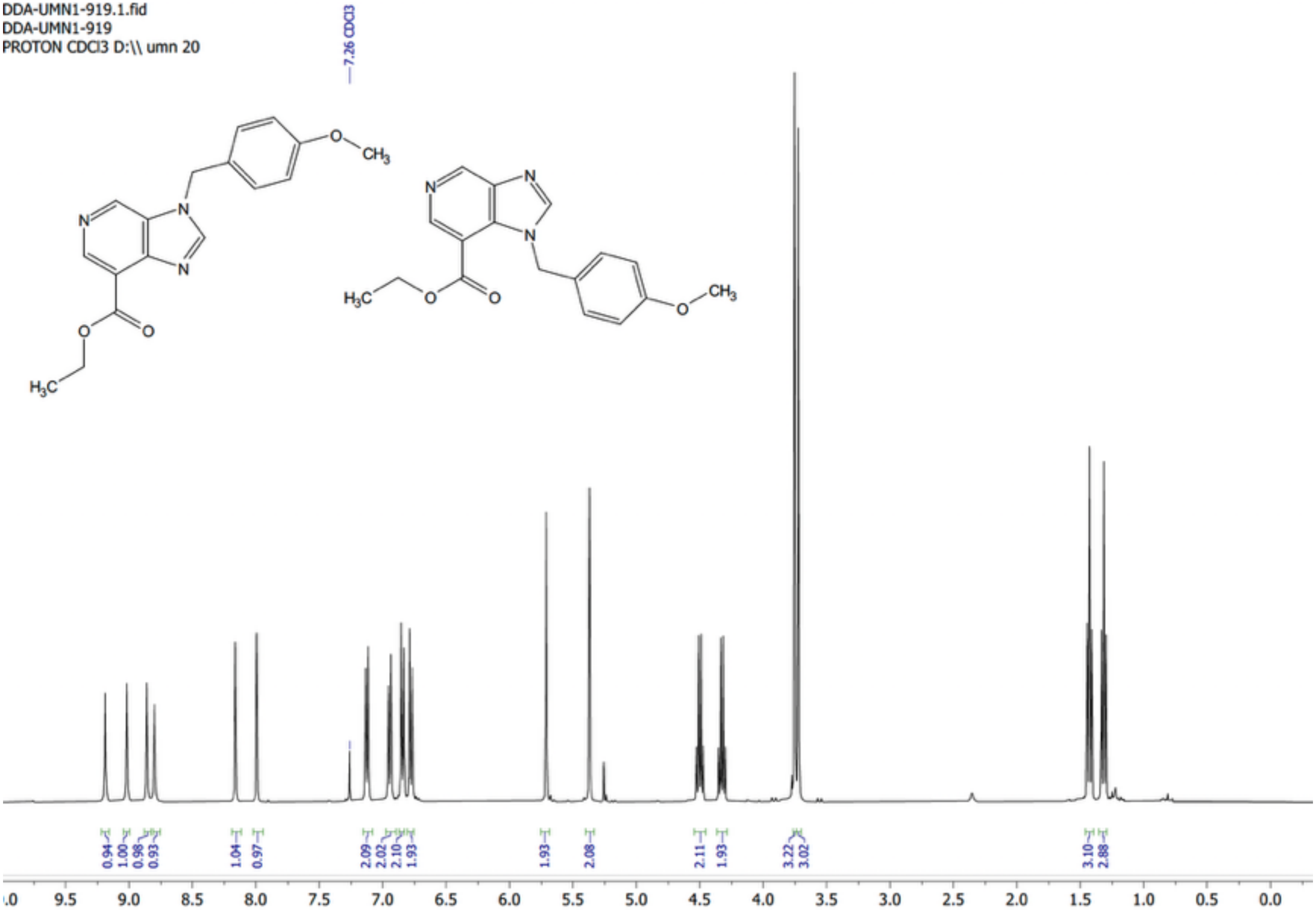

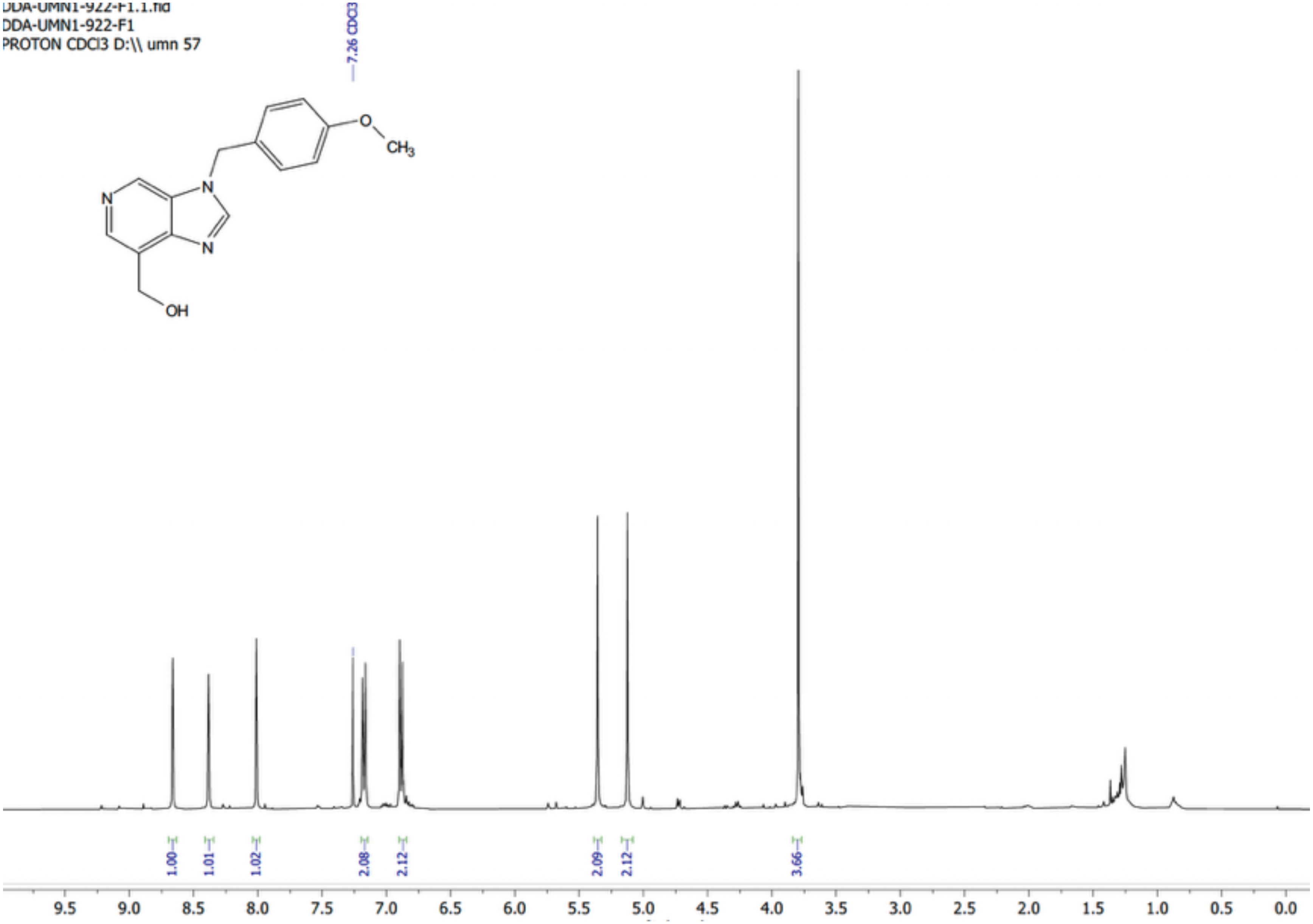

DDA-UMN1-922-F1.1.fid
DDA-UMN1-922-F1
PROTON CDCl3 D:\\ umn 57
7.26 CDCl3
O
CH3
N
N
N
OH
1.00
1.01
1.02
2.08
2.12
2.09
2.12
3.66
9.5 9.0 8.5 8.0 7.5 7.0 6.5 6.0 5.5 5.0 4.5 4.0 3.5 3.0 2.5 2.0 1.5 1.0 0.5 0.0

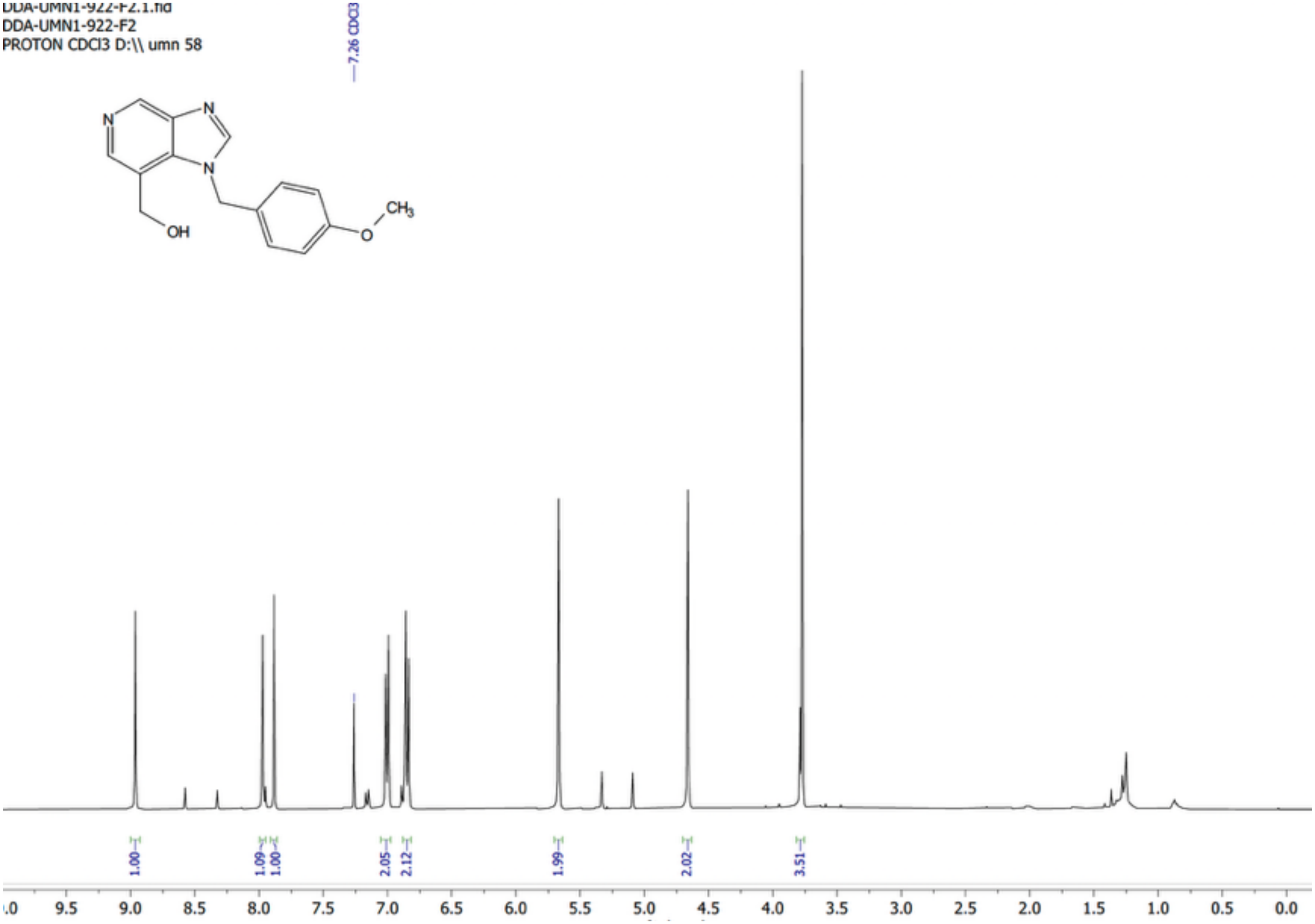

DDA-UMN1-922-F2.1.fid
DDA-UMN1-922-F2
PROTON CDCl3 D:\\ umn 58
7.26 CDCl3
N
N
N
OH
O
$CH_3$
1.00
1.09
1.00
2.05
2.12
1.99
2.02
3.51
9.5 9.0 8.5 8.0 7.5 7.0 6.5 6.0 5.5 5.0 4.5 4.0 3.5 3.0 2.5 2.0 1.5 1.0 0.5 0.0

DDA-UMN1-925.926.1.fid
DDA-UMN1-925.926
PROTON CDCl3 D:\\ umn 41

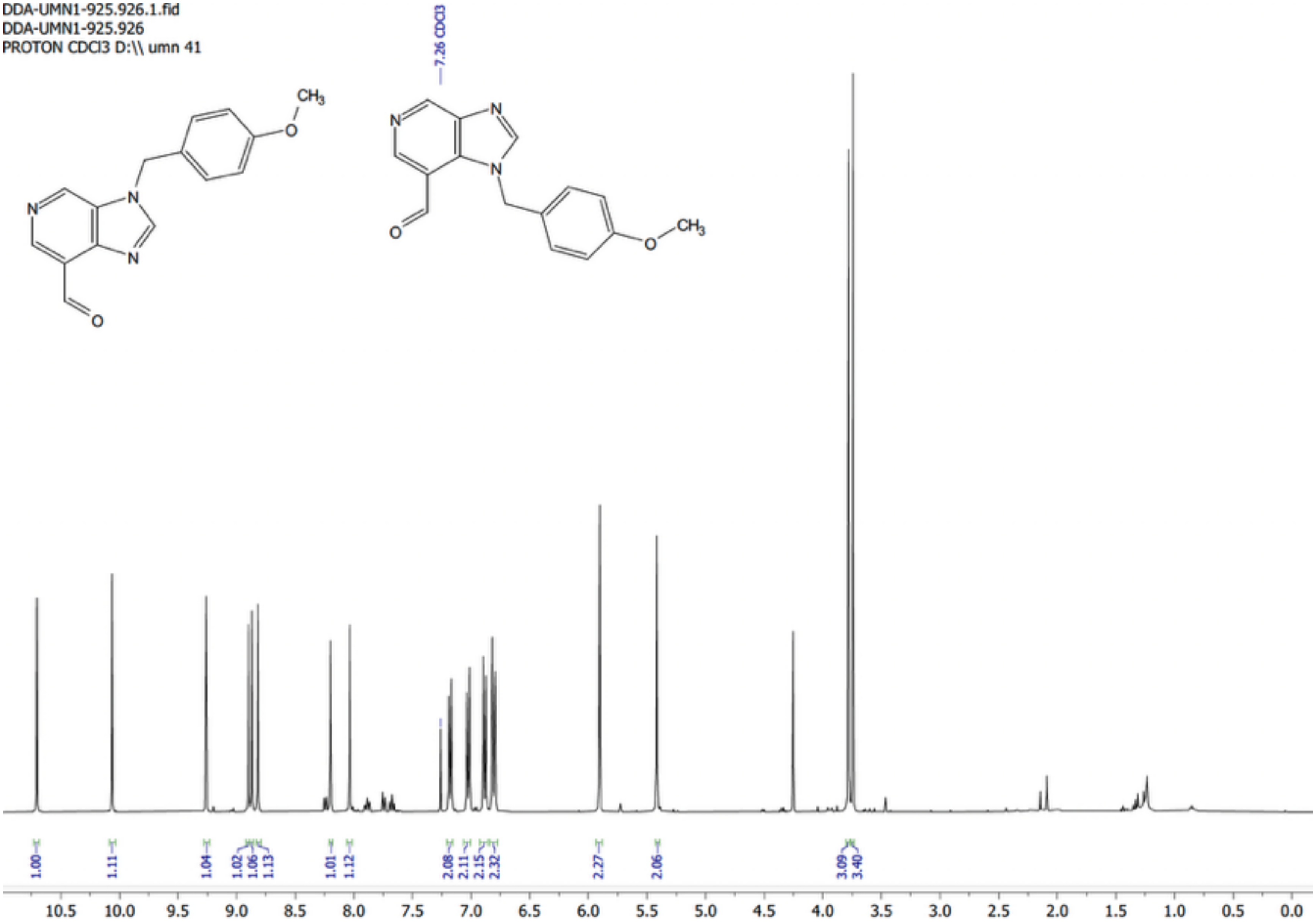

SPC-UMN-210_400MHz_DMSO

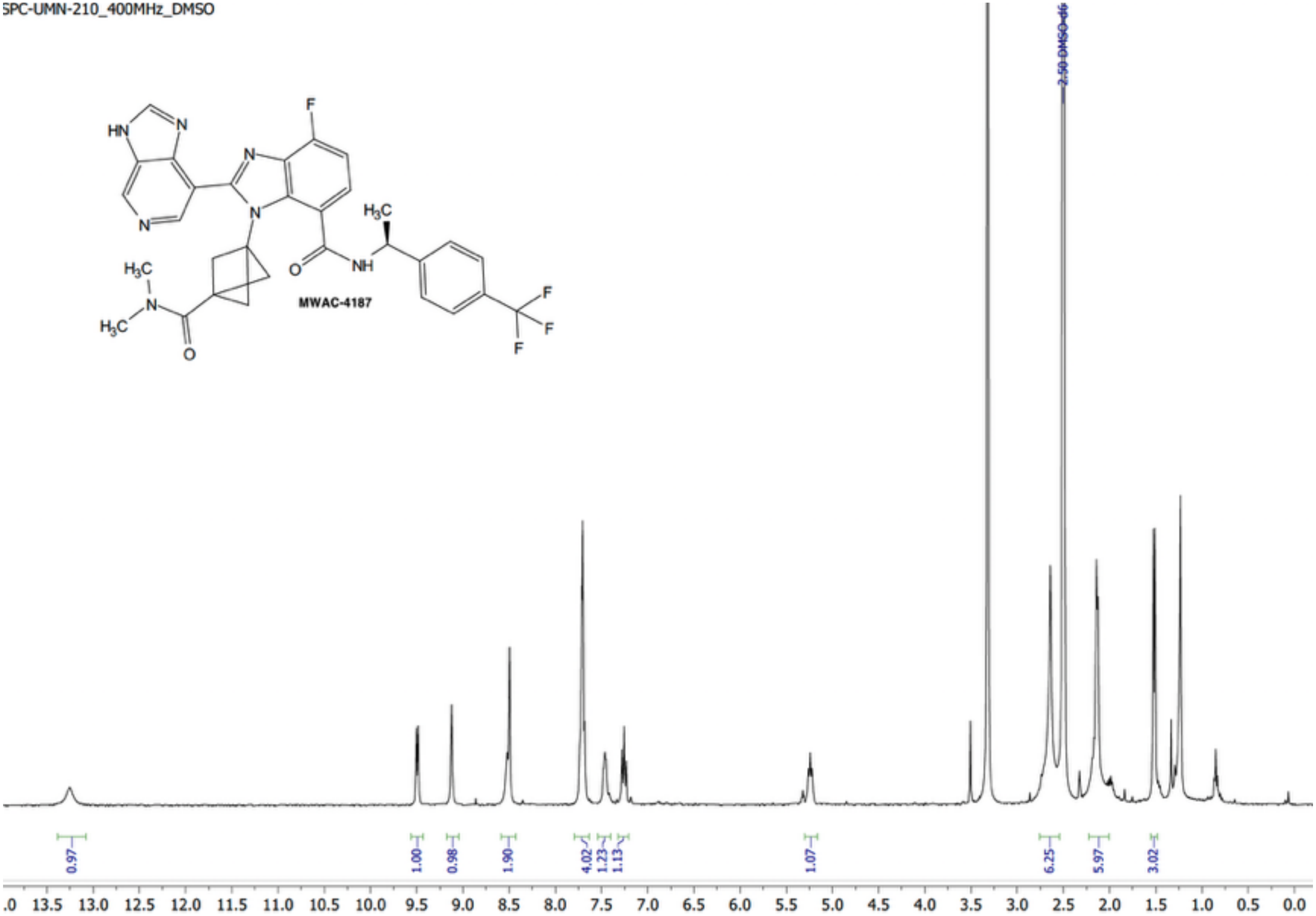

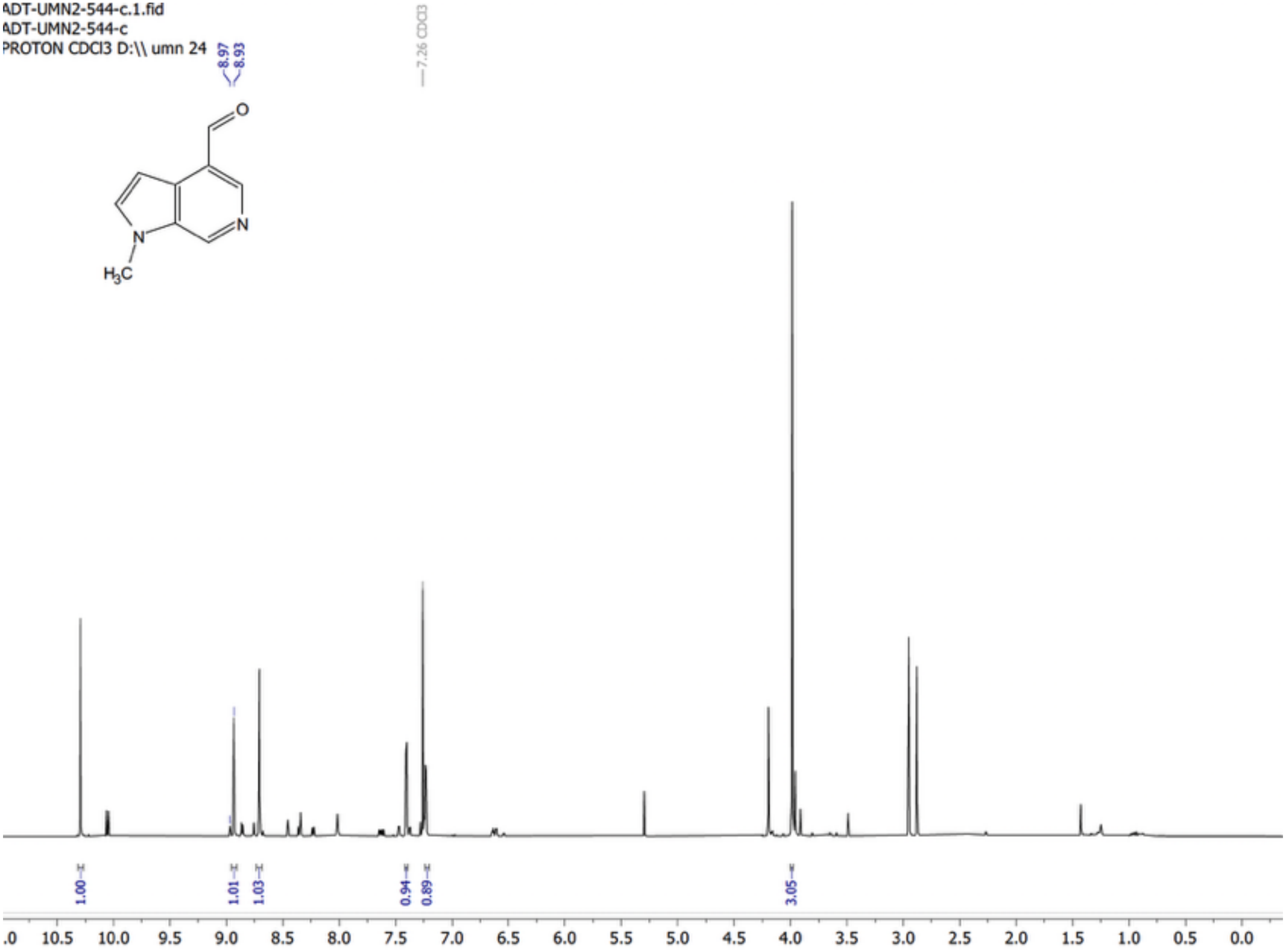

ADT-UMN2-544-c.1.fid
ADT-UMN2-544-c
PROTON CDCl3 D:\\ umn 24
8.97
8.93
7.26 CDCl3
O
N
N
$H_3C$
1.00
1.01
1.03
0.94
0.89
3.05
.0 10.5 10.0 9.5 9.0 8.5 8.0 7.5 7.0 6.5 6.0 5.5 5.0 4.5 4.0 3.5 3.0 2.5 2.0 1.5 1.0 0.5 0.0

SPC-UMN-217_400MHz_DMSO

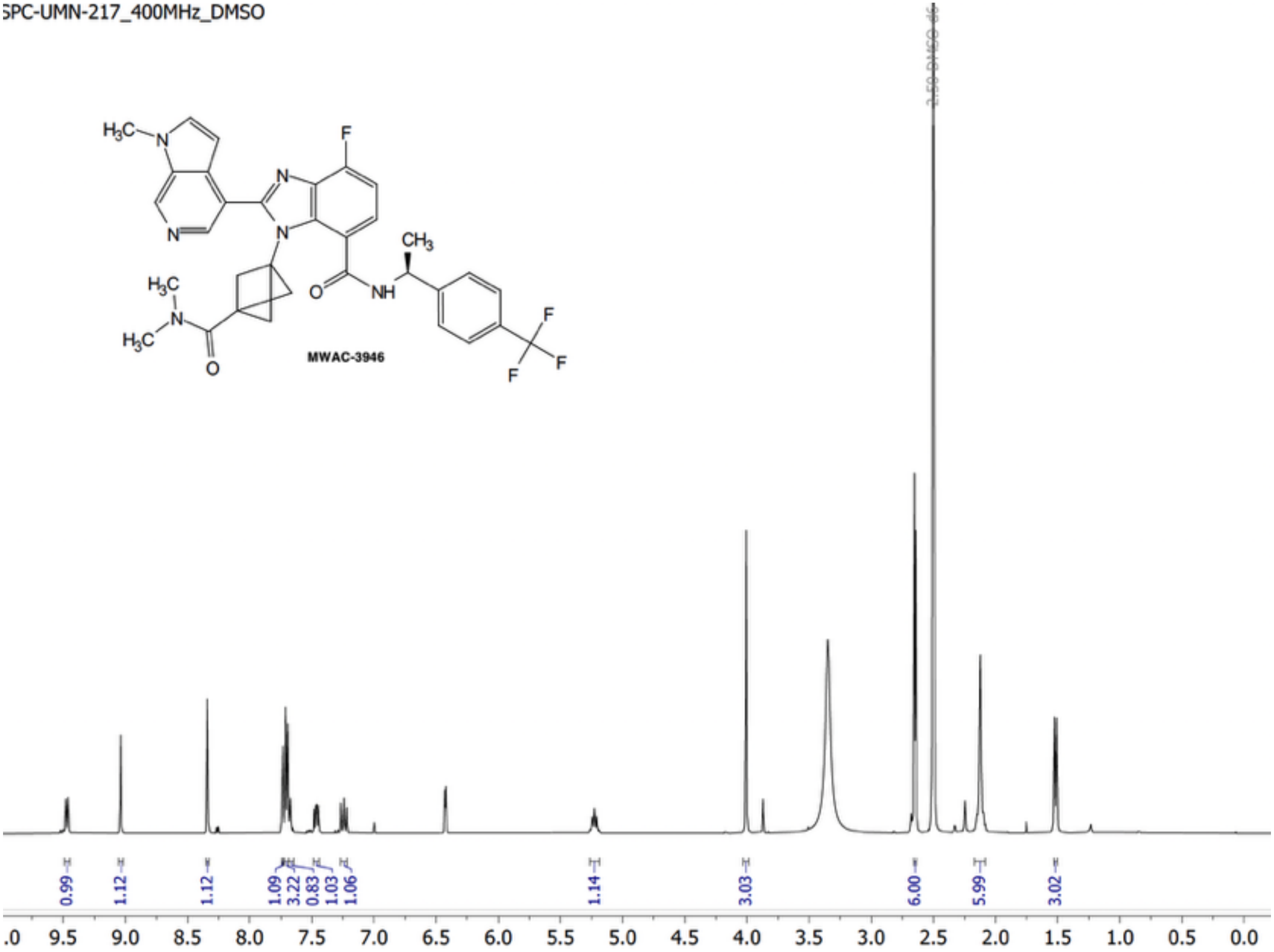

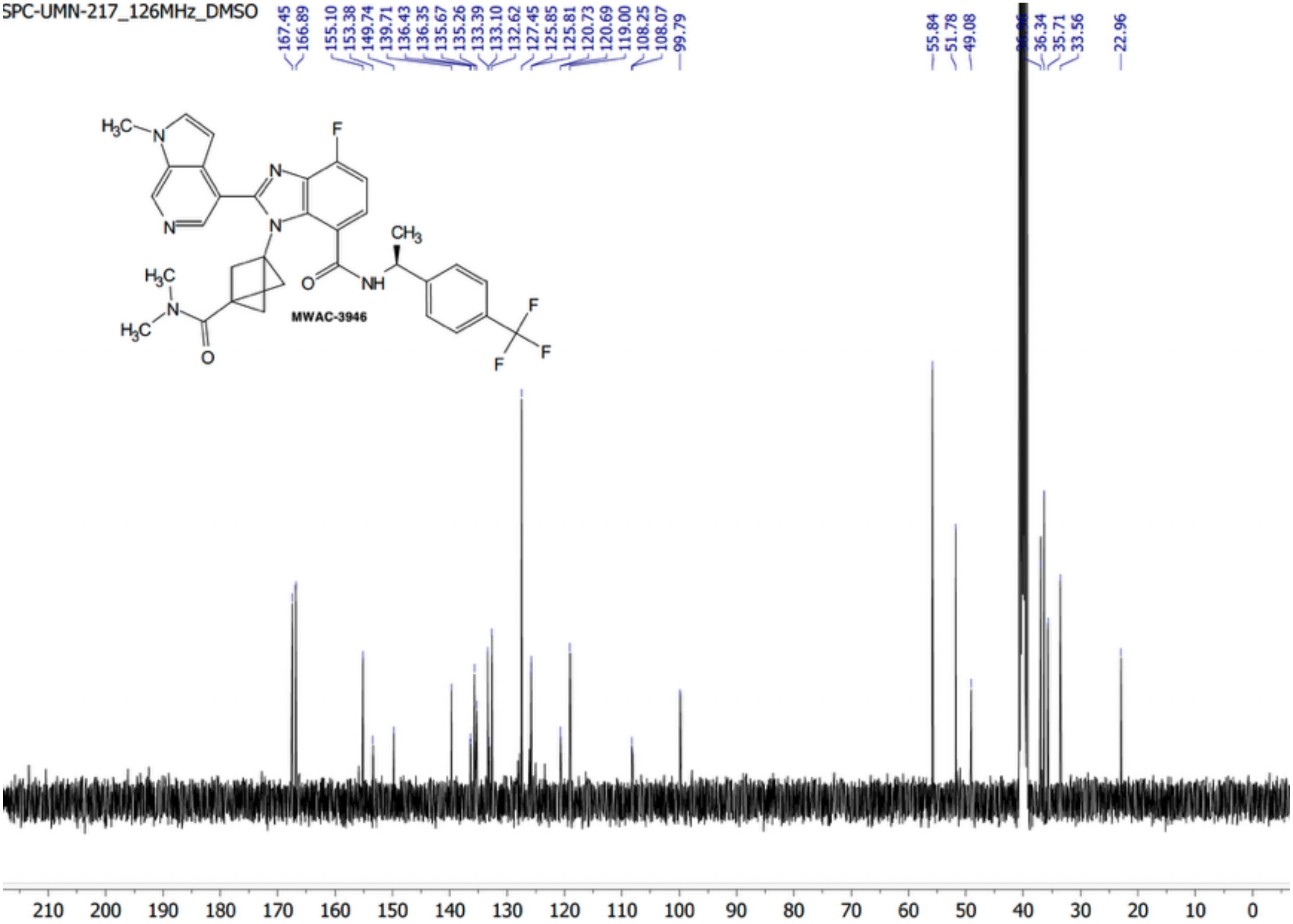

SPC-UMN-217_126MHz_DMSO
167.45
166.89
155.10
153.38
149.74
139.71
136.43
136.35
135.67
135.26
133.39
133.10
132.62
127.45
125.85
125.81
120.73
120.69
119.00
108.25
108.07
99.79
55.84
51.78
49.08
36.96
36.34
35.71
33.56
22.96
$H_3C$
N
N
F
N
N
$CH_3$
O
NH
$H_3C$
N
$H_3C$
O
F
F
F
MWAC-3946
210 200 190 180 170 160 150 140 130 120 110 100 90 80 70 60 50 40 30 20 10 0

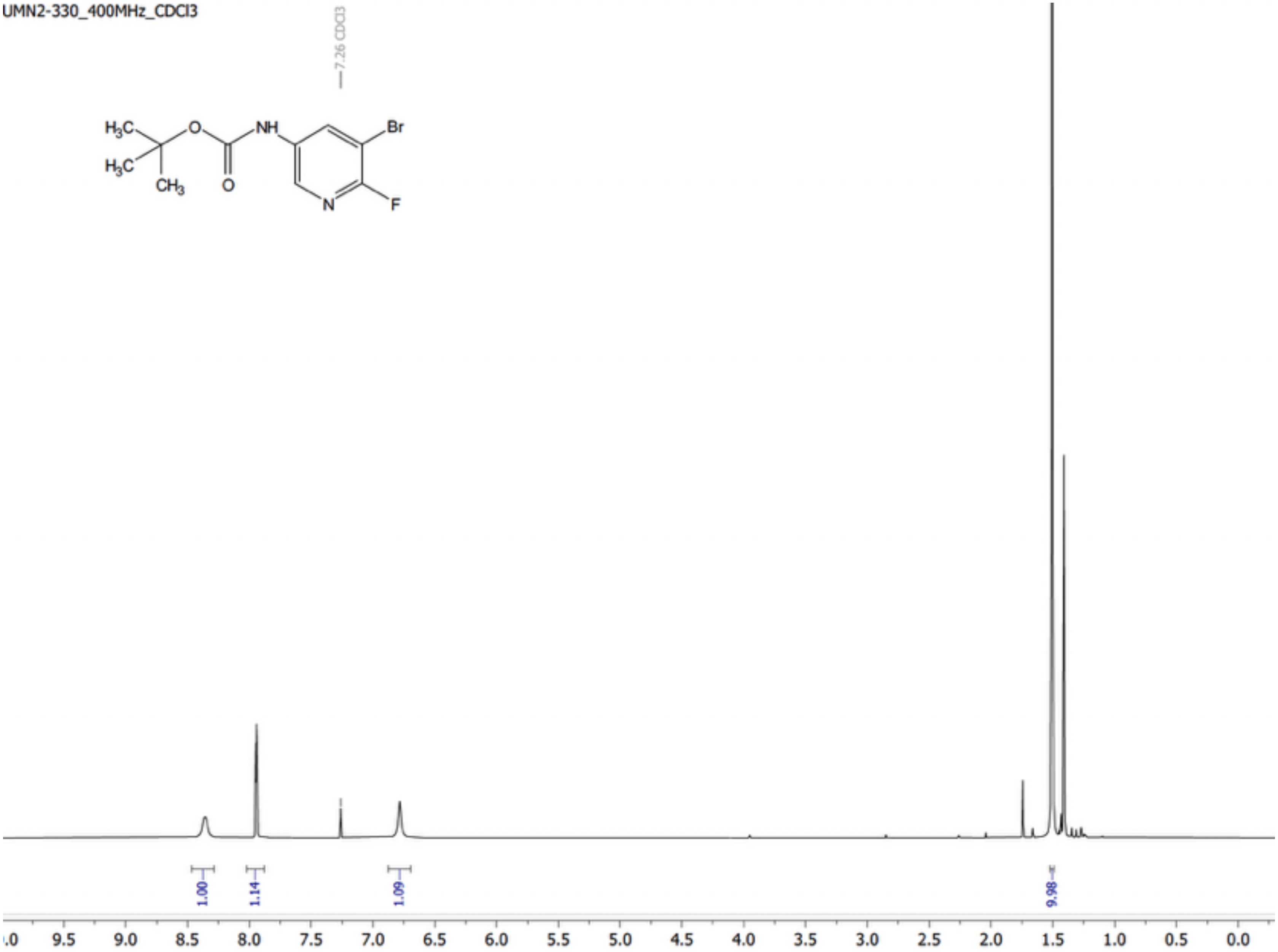

UMN2-330_400MHz_CDCl3
7.26 CDCl3
$H_3C$
$H_3C$
$CH_3$
O
O
NH
N
Br
F
1.00
1.14
1.09
9.98
.0 9.5 9.0 8.5 8.0 7.5 7.0 6.5 6.0 5.5 5.0 4.5 4.0 3.5 3.0 2.5 2.0 1.5 1.0 0.5 0.0

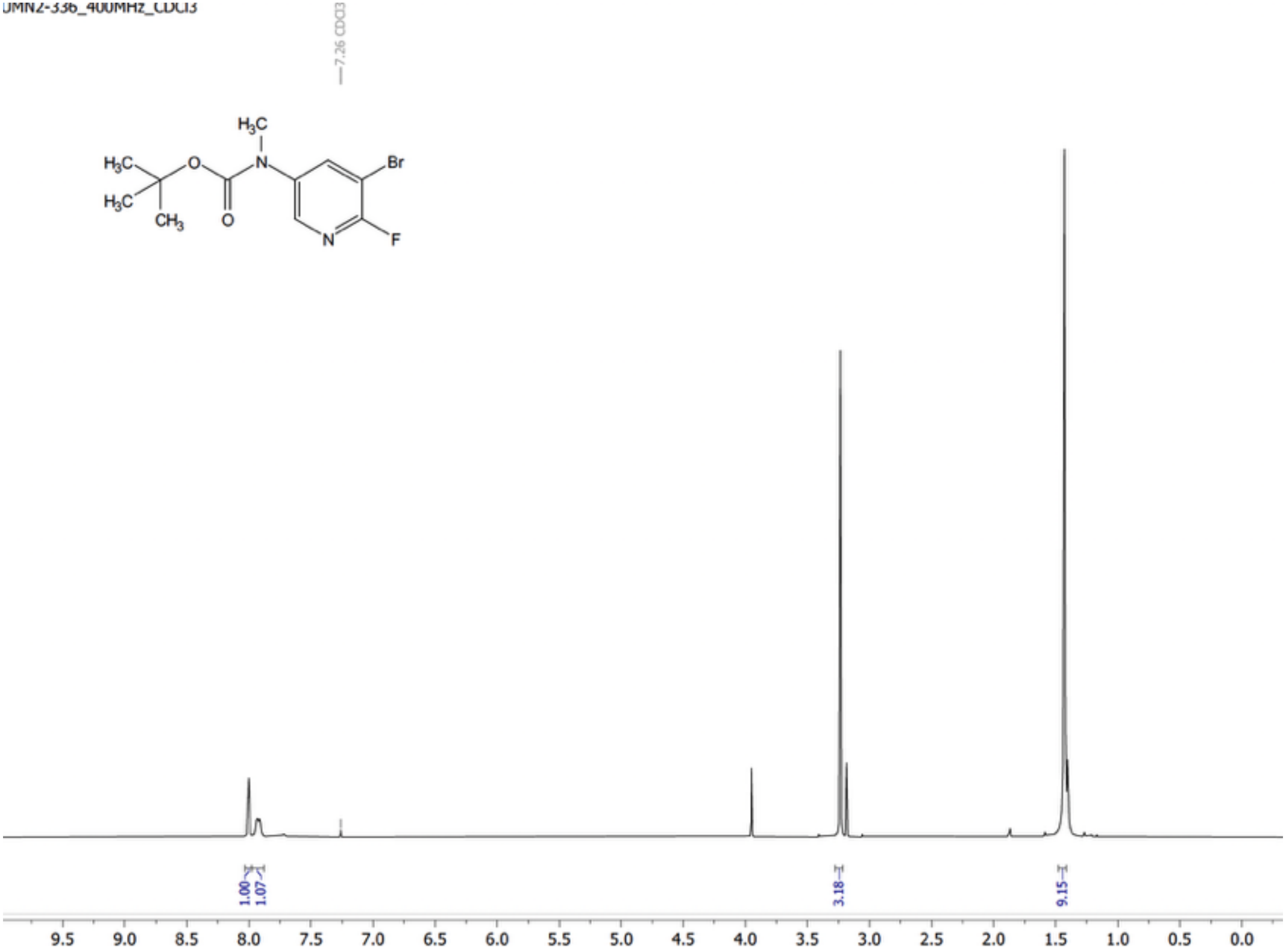

JMN2-336_400MHz_CDCl3
7.26 CDCl3
$H_3C$
$H_3C$
$H_3C$
$CH_3$
O
O
N
N
Br
F
1.00
1.07
3.18
9.15
9.5
9.0
8.5
8.0
7.5
7.0
6.5
6.0
5.5
5.0
4.5
4.0
3.5
3.0
2.5
2.0
1.5
1.0
0.5
0.0

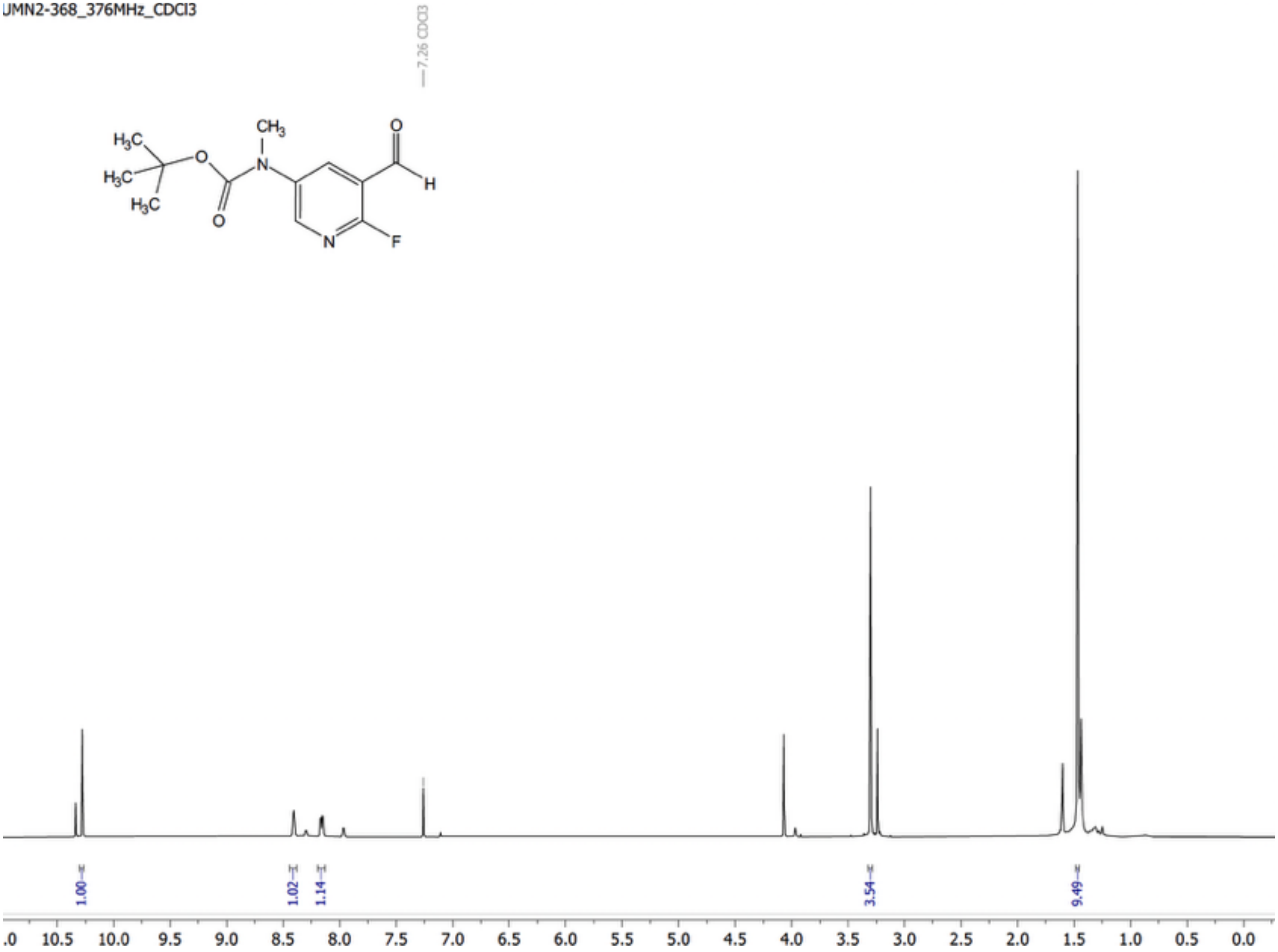

JMN2-368_376MHz_CDCl3
—7.26 CDCl3
$H_3C$
$H_3C$
$H_3C$
O
O
N
$CH_3$
N
F
O
H
1.00
1.02
1.14
3.54
9.49
.0 10.5 10.0 9.5 9.0 8.5 8.0 7.5 7.0 6.5 6.0 5.5 5.0 4.5 4.0 3.5 3.0 2.5 2.0 1.5 1.0 0.5 0.0

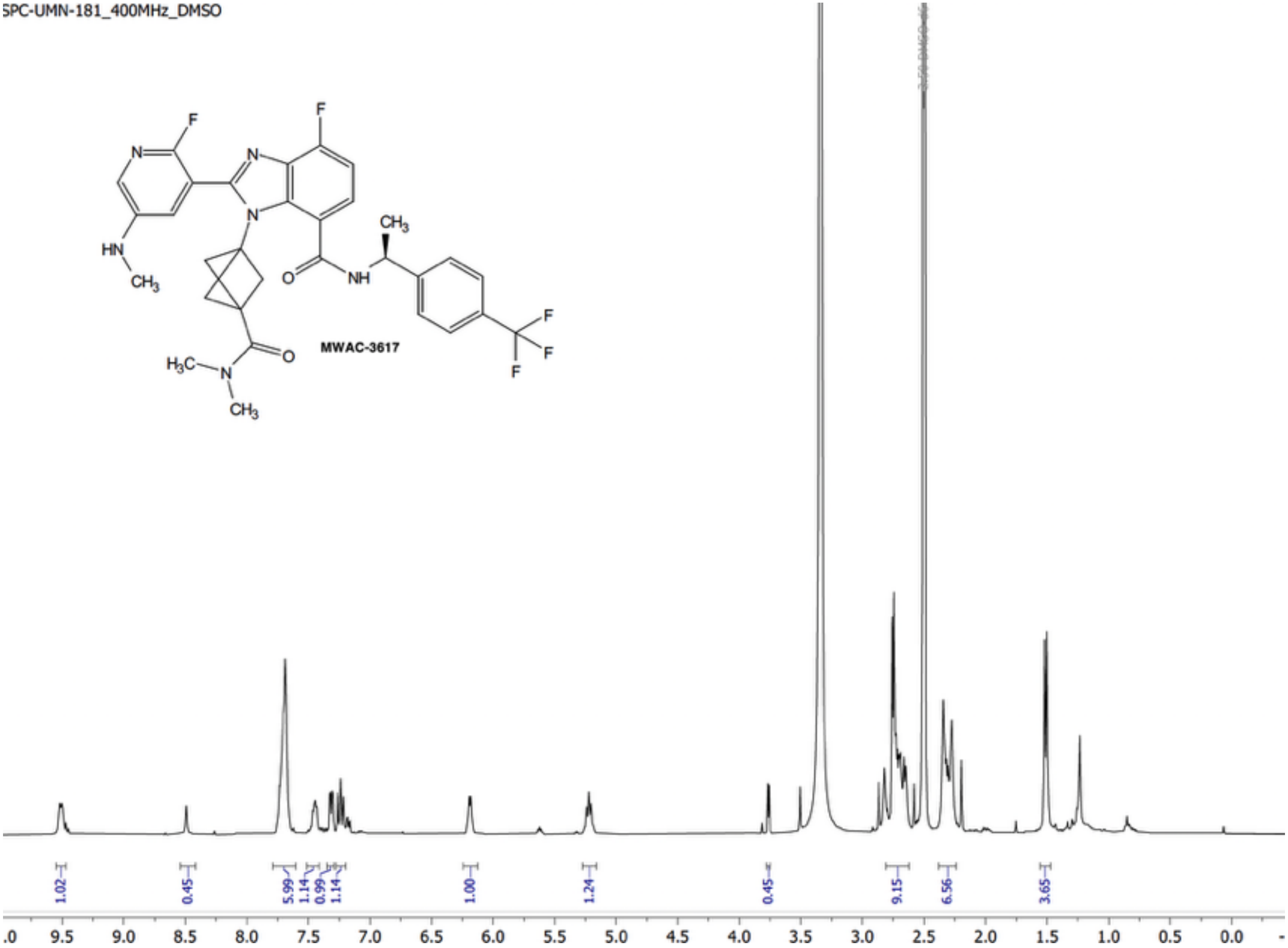

SPC-UMN-181_400MHz_DMSO
2.50 DMSO
F
F
N
N
N
HN
$CH_3$
$CH_3$
O
NH
F
F
F
O
$H_3C$
N
$CH_3$
MWAC-3617
1.02
0.45
5.99
1.14
0.99
1.14
1.00
1.24
0.45
9.15
6.56
3.65
.0 9.5 9.0 8.5 8.0 7.5 7.0 6.5 6.0 5.5 5.0 4.5 4.0 3.5 3.0 2.5 2.0 1.5 1.0 0.5 0.0 -

SPC-UMN-182_400MHz_DMSO

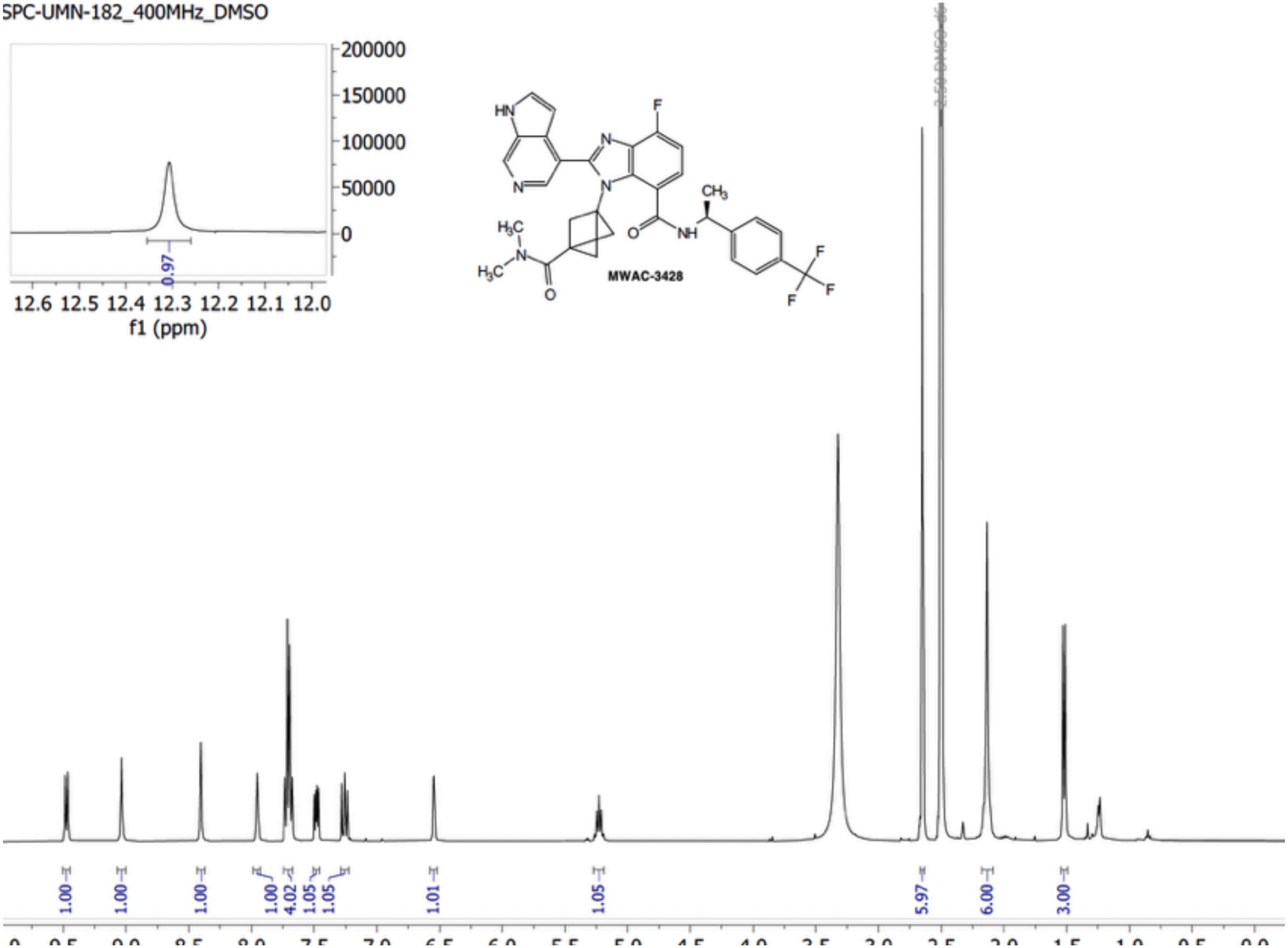

SPC-UMN-182_126MHz_DMSO

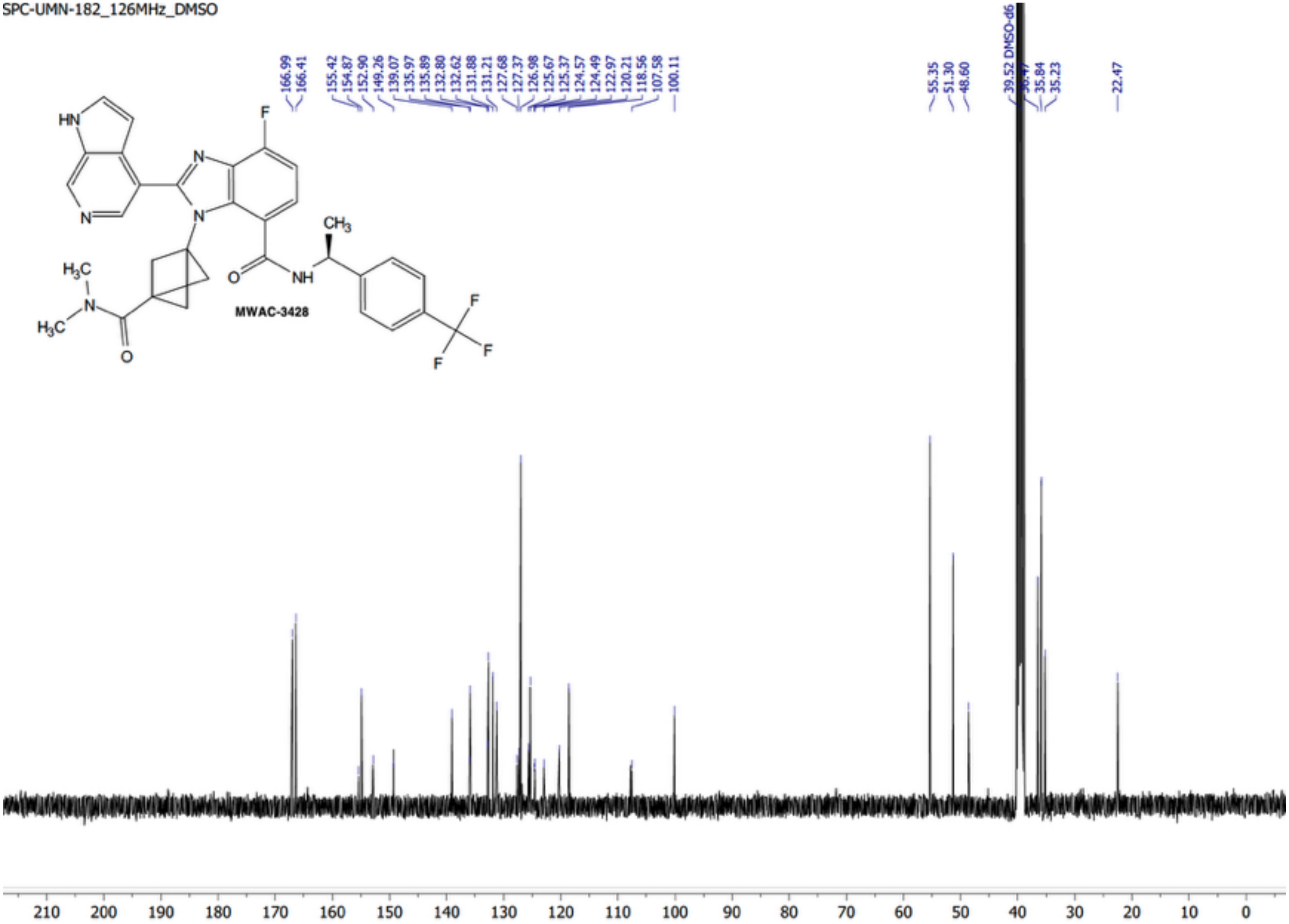

DDA-UMN1-532.1.fid
DDA-UMN1-532
PROTON MeOD D:\\ umn 56

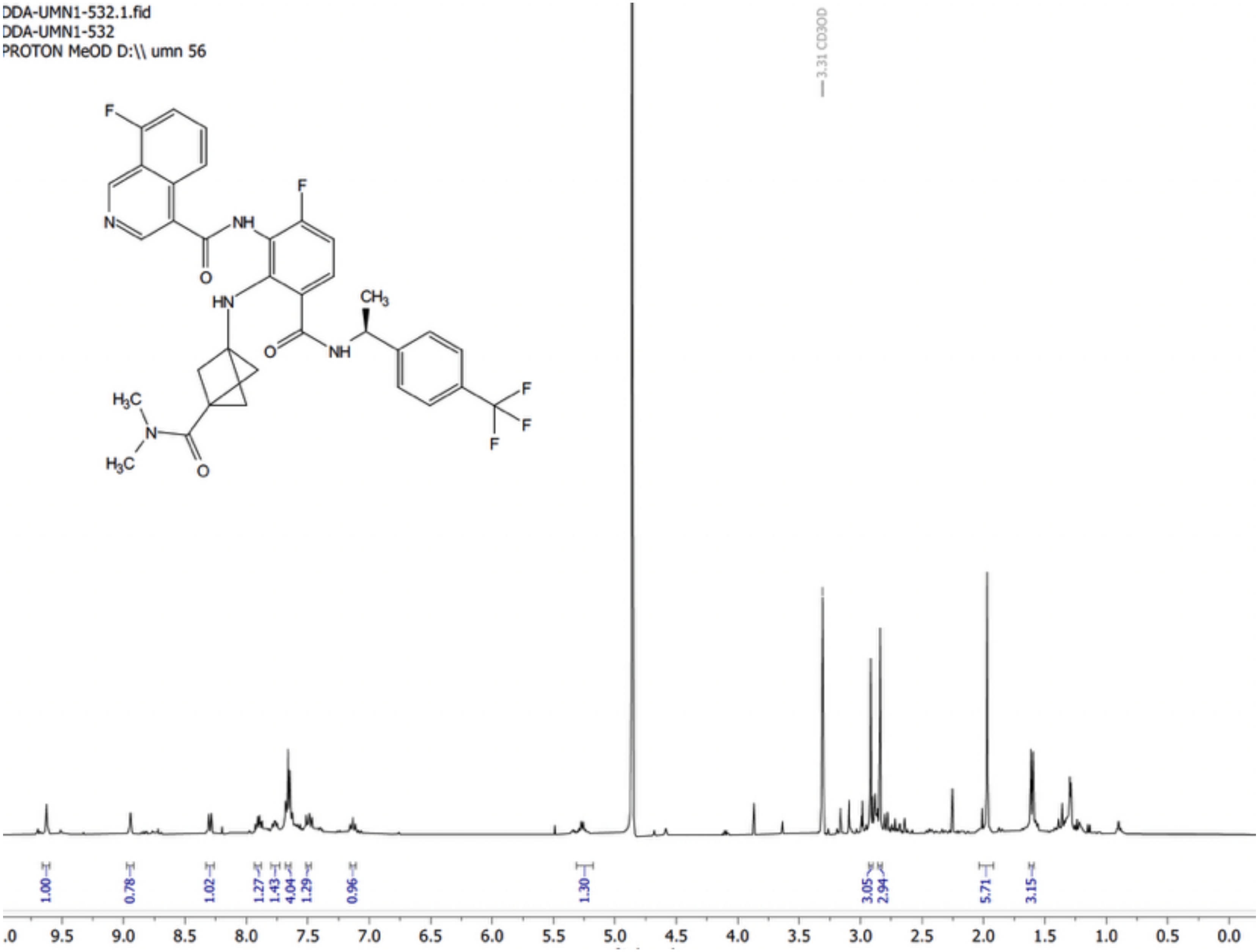

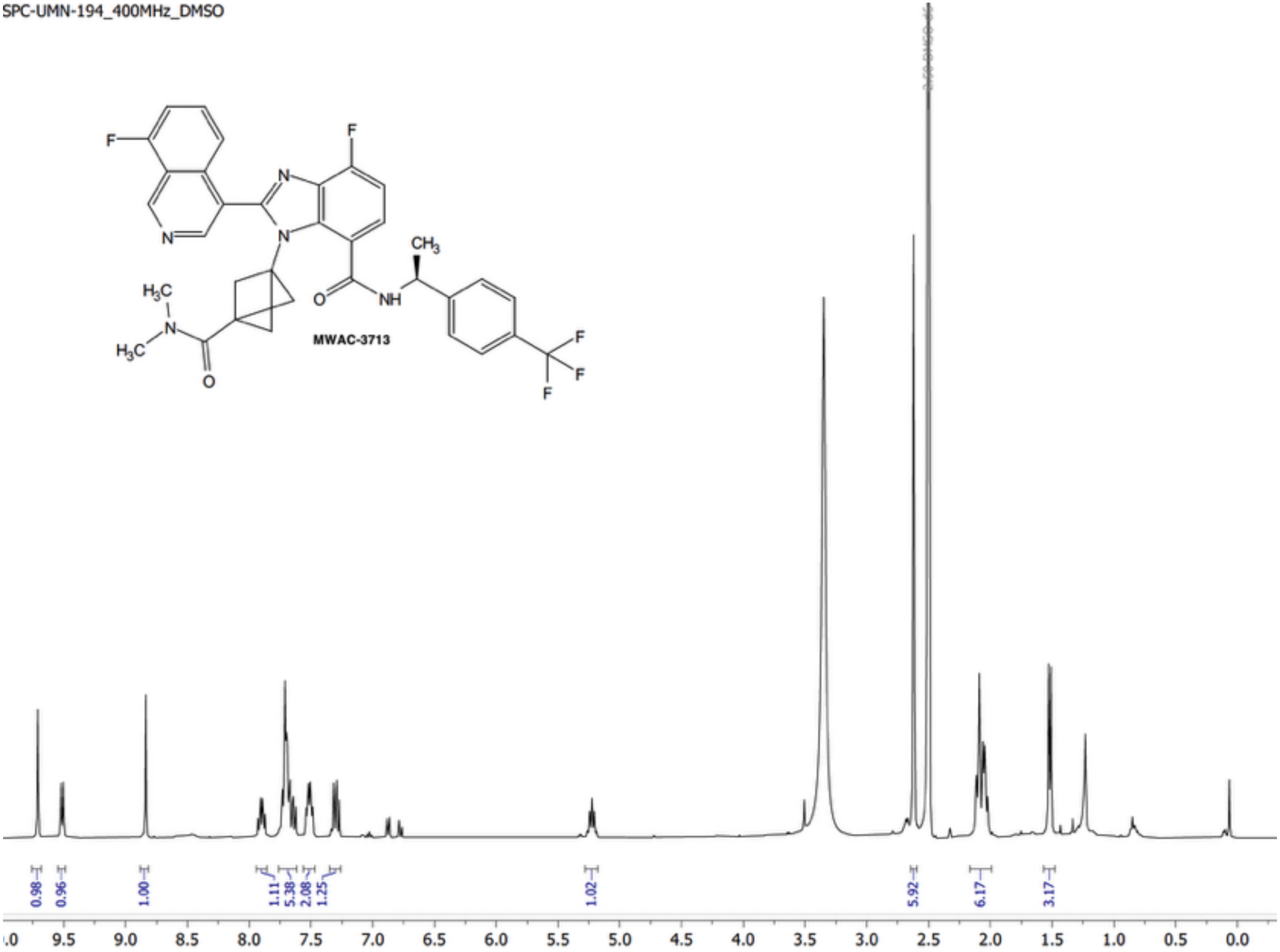

SPC-UMN-194_400MHz_DMSO
F
F
N
N
N
$CH_3$
O
NH
$H_3C$
N
$H_3C$
O
F
F
F
MWAC-3713
2.50 DMSO-d6
0.98
0.96
1.00
1.11
5.38
2.08
1.25
1.02
5.92
6.17
3.17
.0
9.5
9.0
8.5
8.0
7.5
7.0
6.5
6.0
5.5
5.0
4.5
4.0
3.5
3.0
2.5
2.0
1.5
1.0
0.5
0.0

SPC-UMN-194_126MHz_DMSO

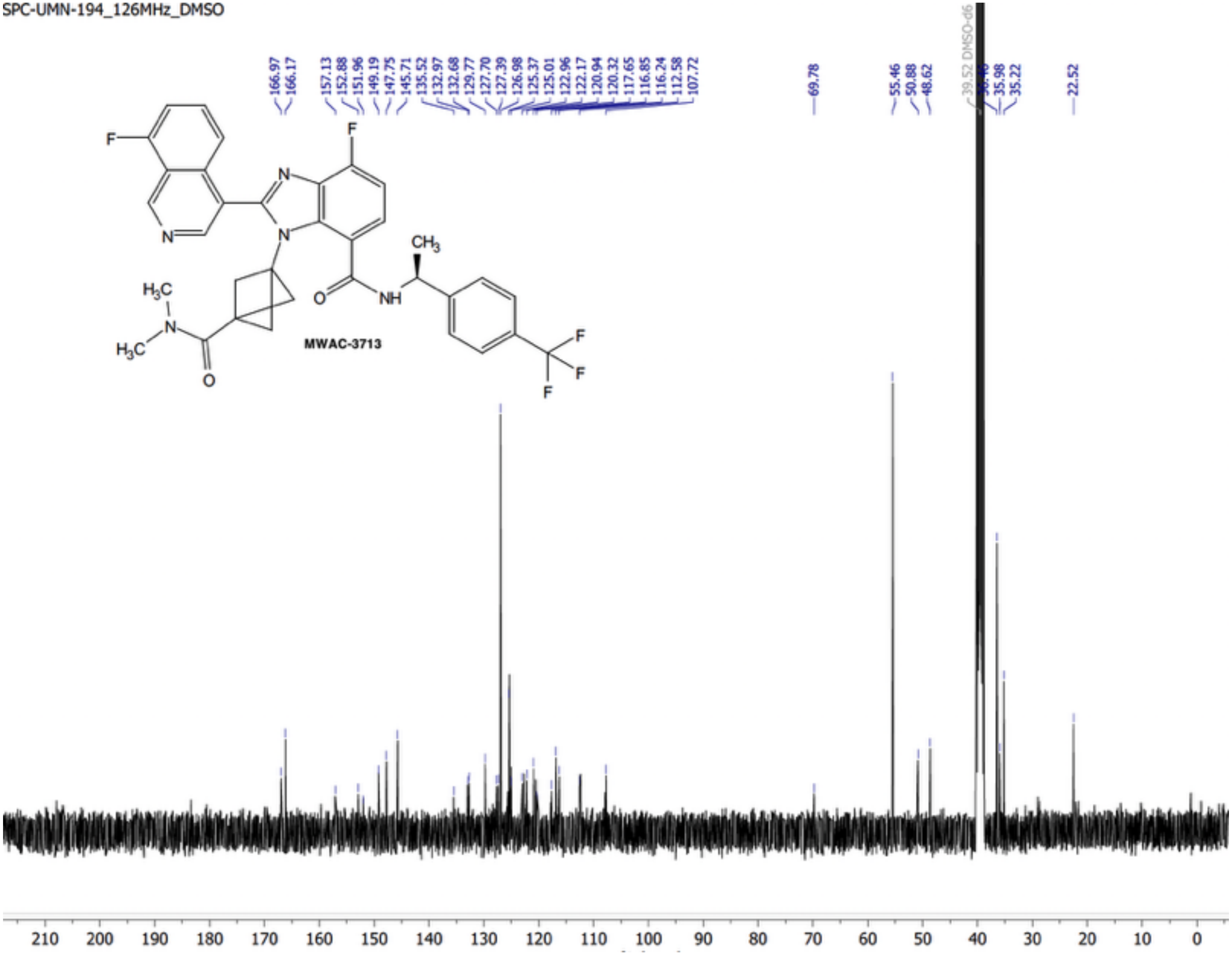

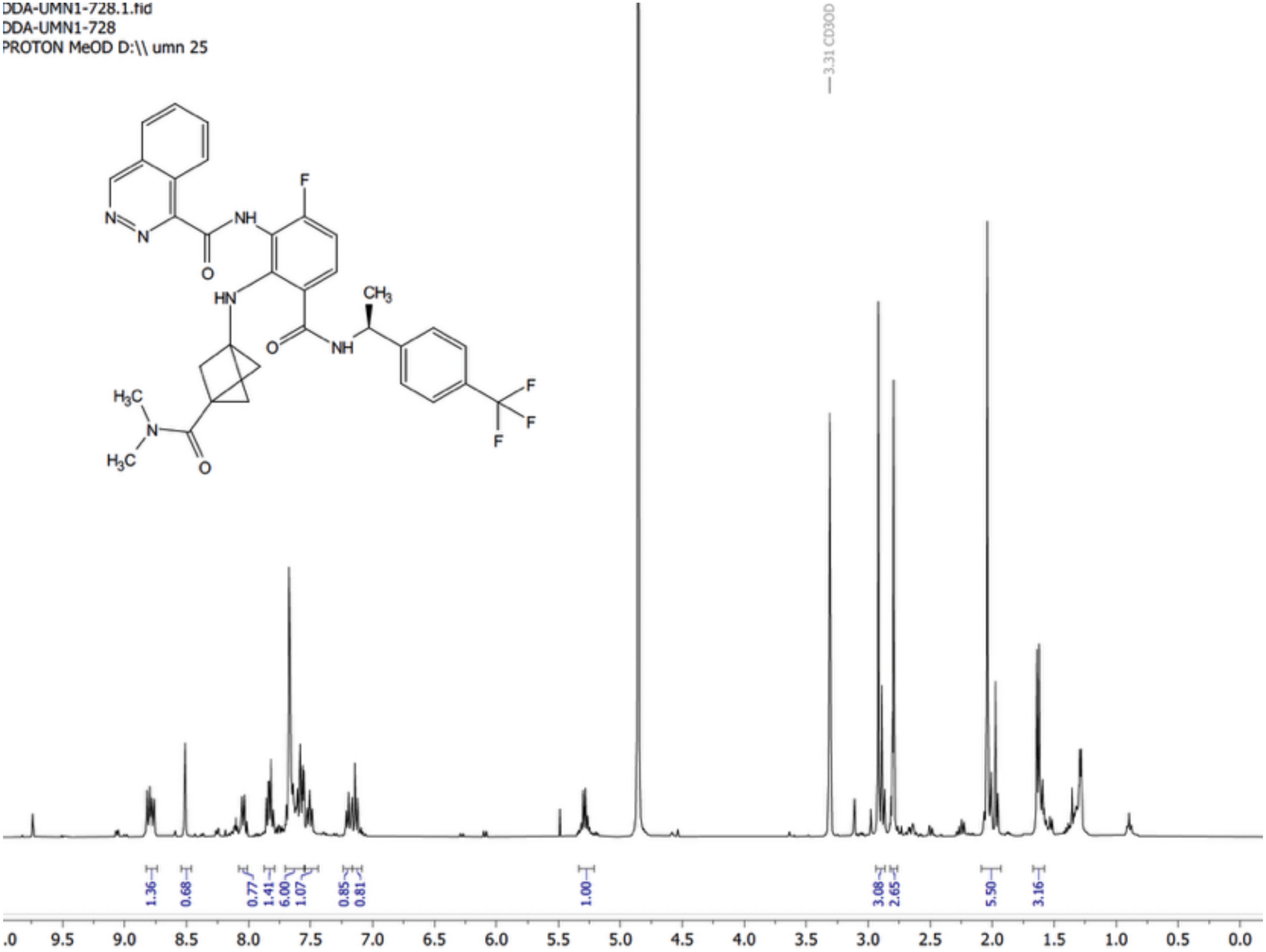

DDA-UMN1-728.1.fid
DDA-UMN1-728
PROTON MeOD D:\\ umn 25
3.31 CD3OD
F
NH
N
N
O
HN
$CH_3$
O
NH
$H_3C$
N
$H_3C$
O
F
F
F
1.36
0.68
0.77
1.41
6.00
1.07
0.85
0.81
1.00
3.08
2.65
5.50
3.16
.0 9.5 9.0 8.5 8.0 7.5 7.0 6.5 6.0 5.5 5.0 4.5 4.0 3.5 3.0 2.5 2.0 1.5 1.0 0.5 0.0

SPC-UMN-171_400MHz_DMSO

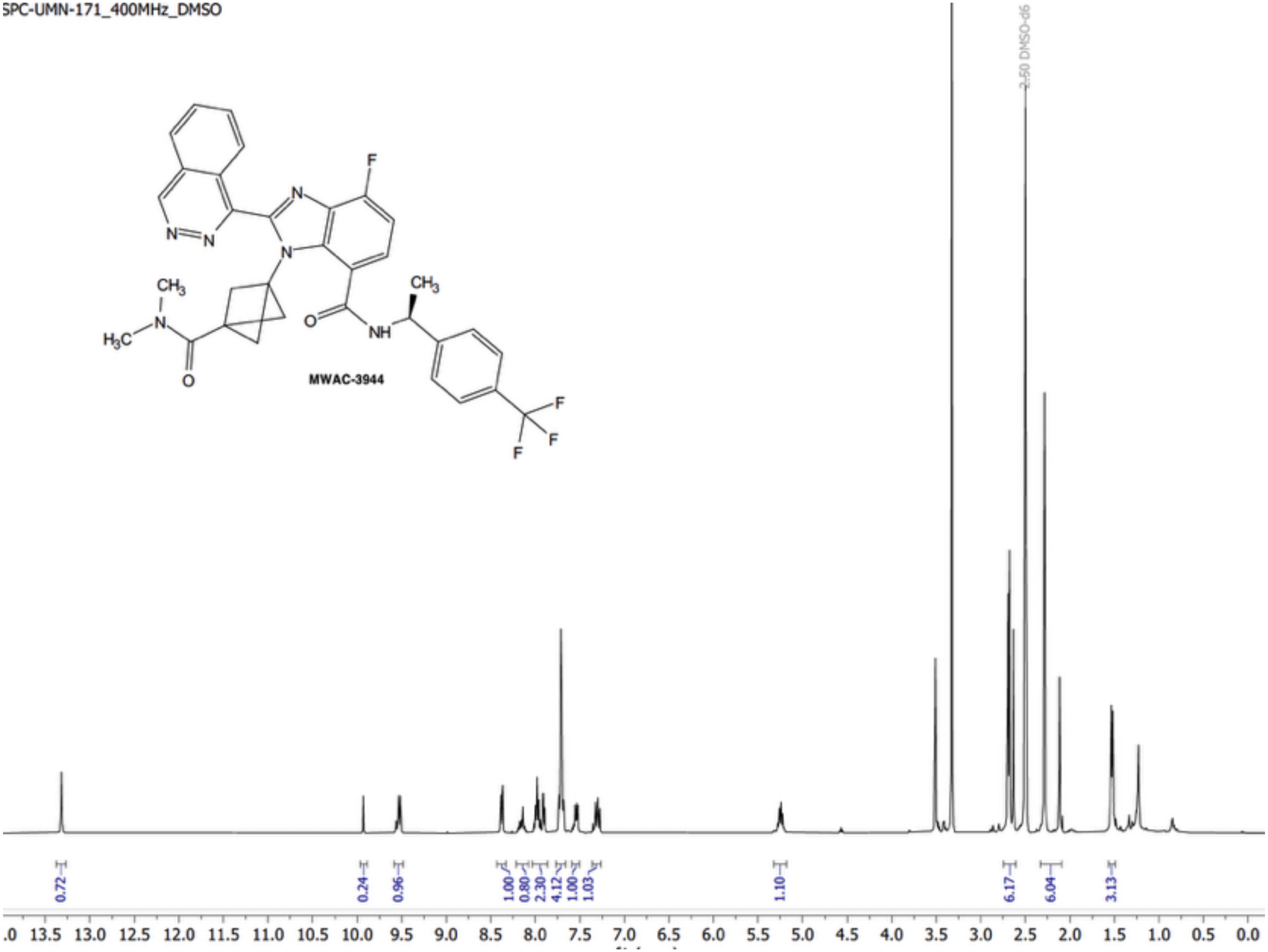

SPC-UMN-171_126MHz_DMSO

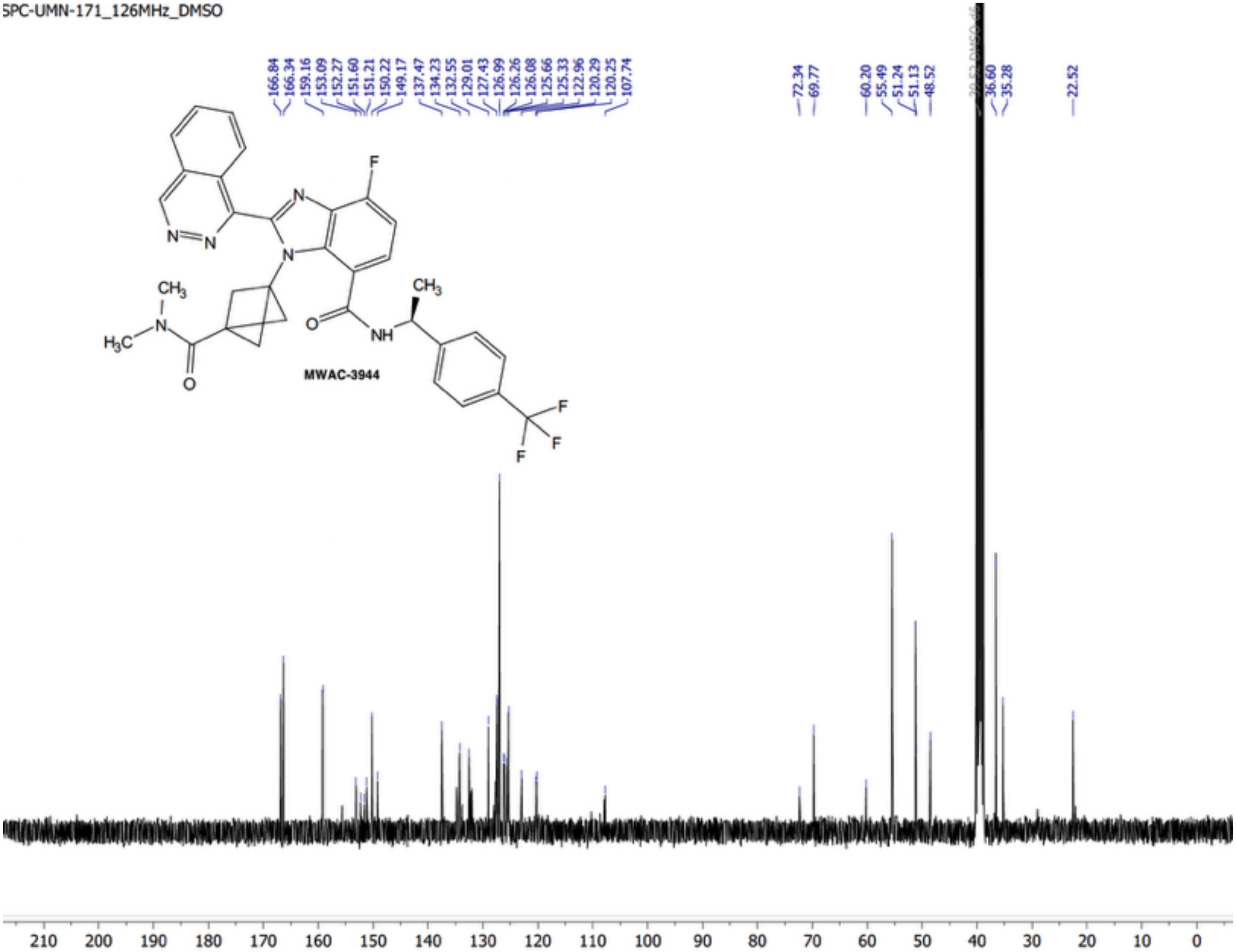

SPC-UMN-180_400MHz_DMSO

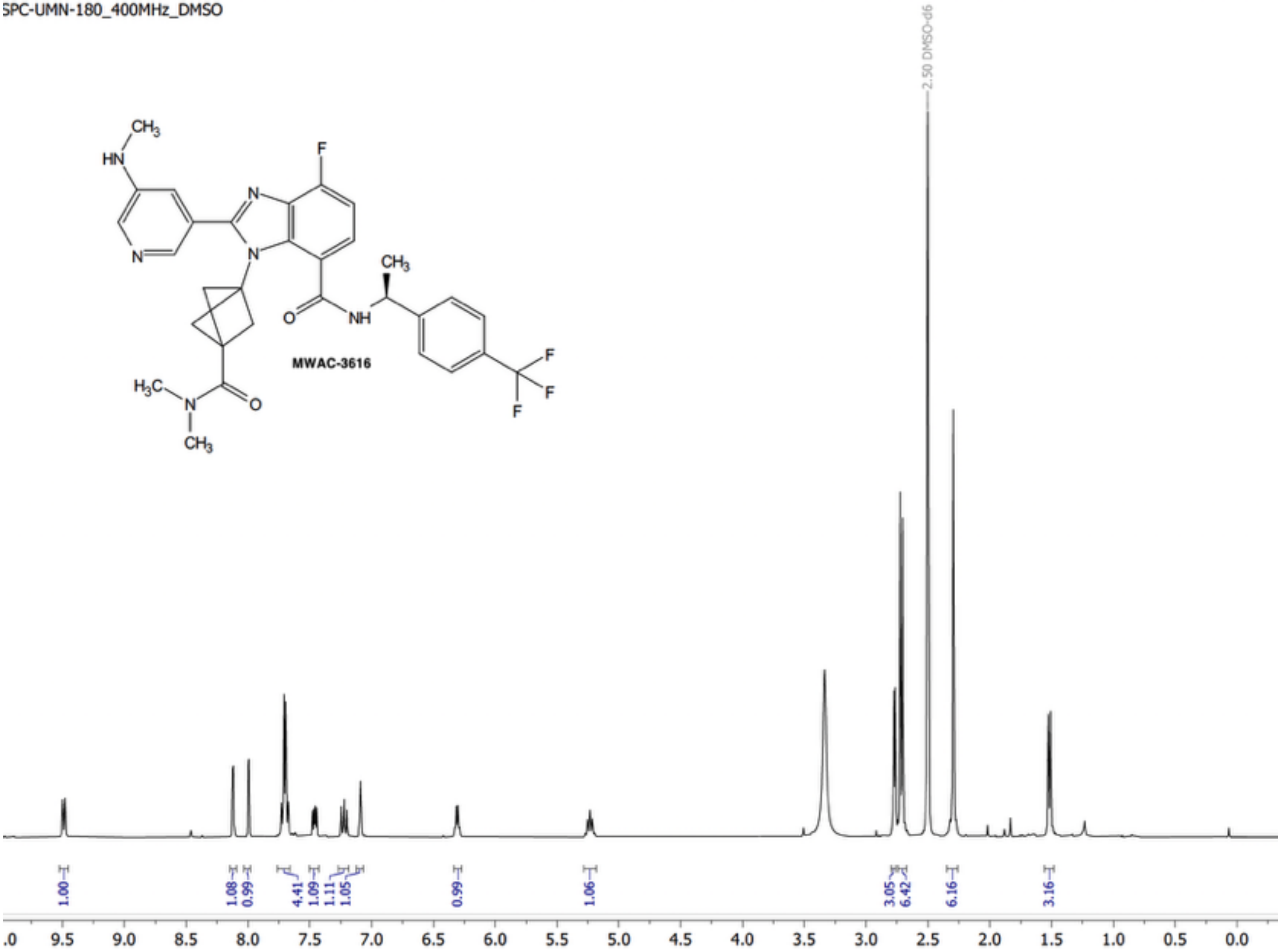

SPC-UMN-180_126MHz_DMSO

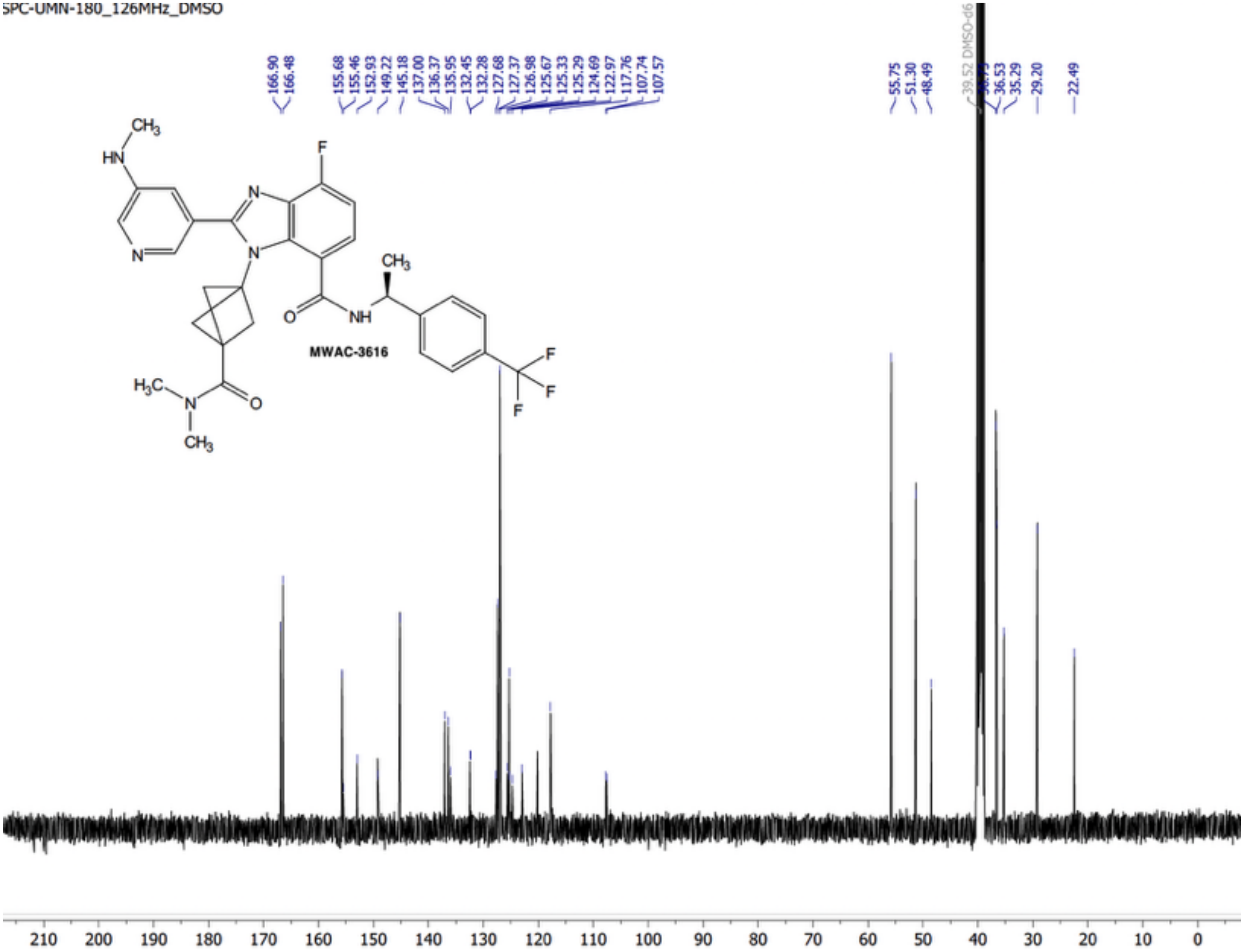

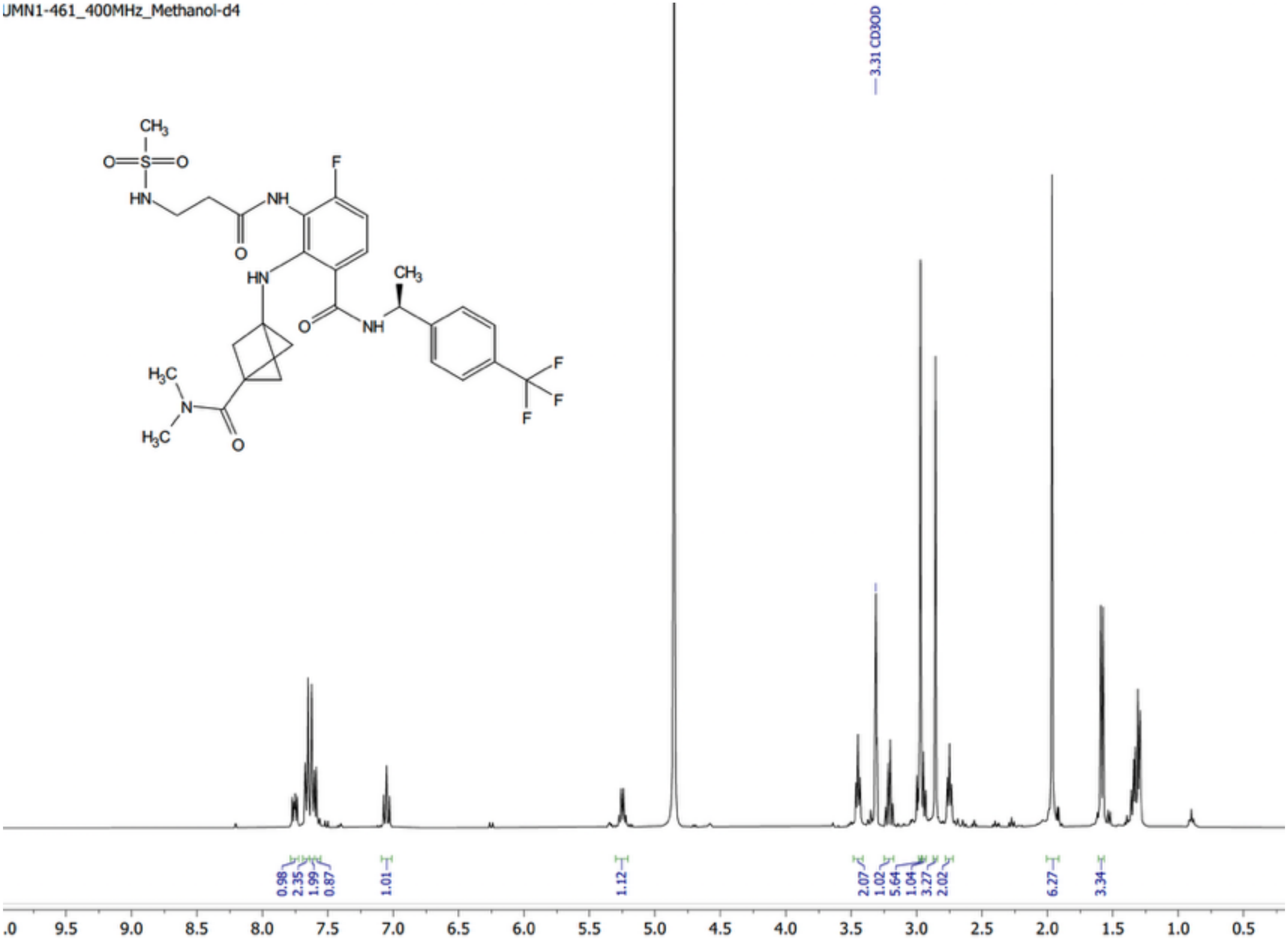

UMN1-461_400MHz_Methanol-d4
3.31 CD3OD
$CH_3$
O
S
O
HN
NH
F
O
HN
$CH_3$
O
NH
$H_3C$
N
$H_3C$
O
F
F
F
0.98
2.35
1.99
0.87
1.01
1.12
2.07
1.02
5.64
1.04
3.27
2.02
6.27
3.34
.0 9.5 9.0 8.5 8.0 7.5 7.0 6.5 6.0 5.5 5.0 4.5 4.0 3.5 3.0 2.5 2.0 1.5 1.0 0.5

SPC-UMN-183_400MHz_DMSO

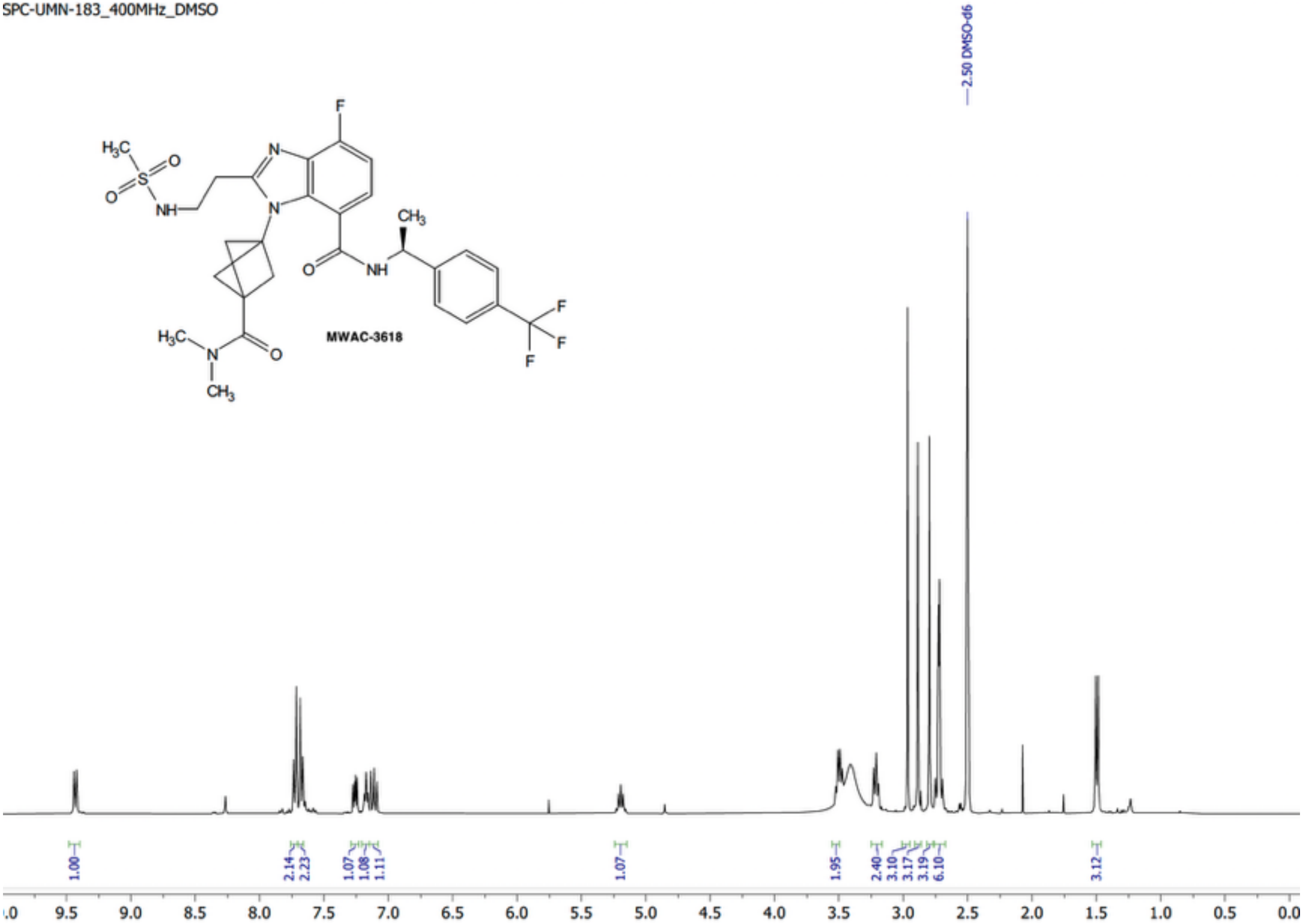

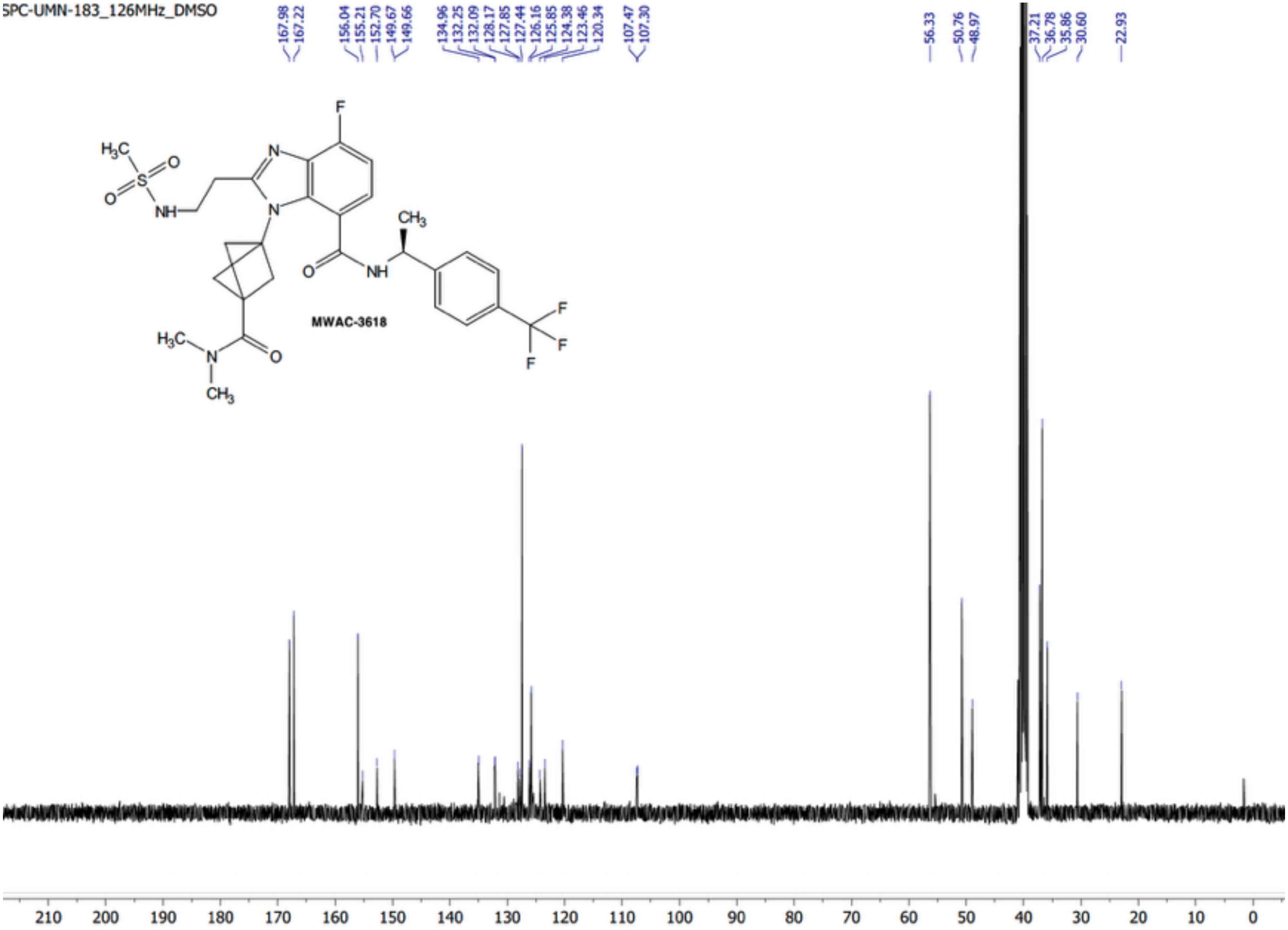

SPC-UMN-183_126MHz_DMSO
167.98
167.22
156.04
155.21
152.70
149.67
149.66
134.96
132.25
132.09
128.17
127.85
127.44
126.16
125.85
124.38
123.46
120.34
107.47
107.30
56.33
50.76
48.97
37.21
36.78
35.86
30.60
22.93
F
N
N
$H_3C$
S
O
O
NH
$CH_3$
O
NH
F
F
F
$H_3C$
N
O
$CH_3$
MWAC-3618
210 200 190 180 170 160 150 140 130 120 110 100 90 80 70 60 50 40 30 20 10 0

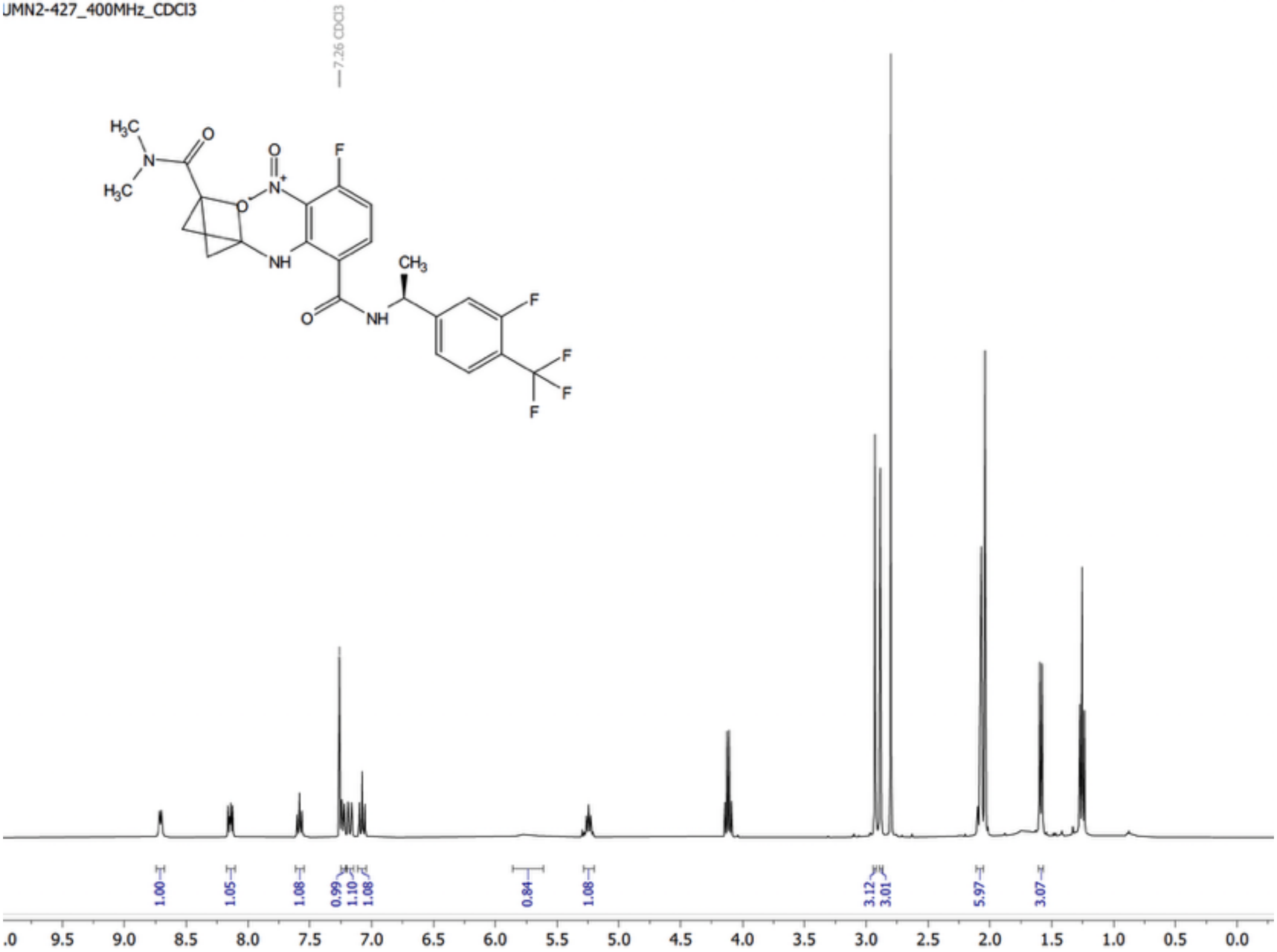

[illegible]UMN2-427_400MHz_CDCl3
7.26 CDCl3
$H_3C$
$H_3C$
N
O
O
$N^+$
$O^-$
F
NH
O
NH
$CH_3$
F
F
F
F
1.00
1.05
1.08
0.99
1.10
1.08
0.84
1.08
3.12
3.01
5.97
3.07
.0 9.5 9.0 8.5 8.0 7.5 7.0 6.5 6.0 5.5 5.0 4.5 4.0 3.5 3.0 2.5 2.0 1.5 1.0 0.5 0.0

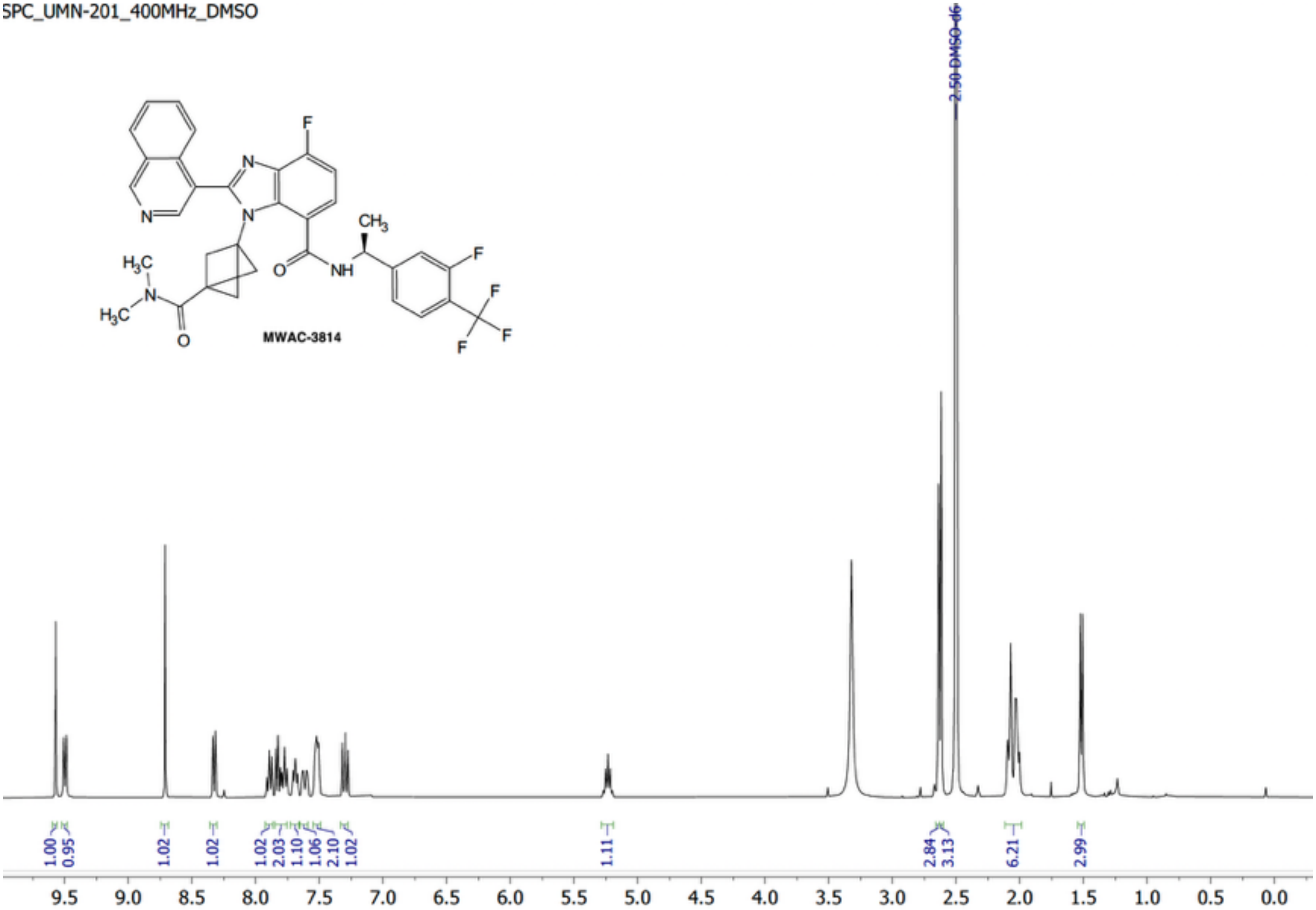

SPC_UMN-201_400MHz_DMSO
F
N
N
N
$CH_3$
O
NH
F
F
F
F
$H_3C$
$H_3C$
N
O
MWAC-3814
2.50 DMSO-d6
1.00
0.95
1.02
1.02
1.02
2.03
1.10
1.06
2.10
1.02
1.11
2.84
3.13
6.21
2.99
9.5 9.0 8.5 8.0 7.5 7.0 6.5 6.0 5.5 5.0 4.5 4.0 3.5 3.0 2.5 2.0 1.5 1.0 0.5 0.0

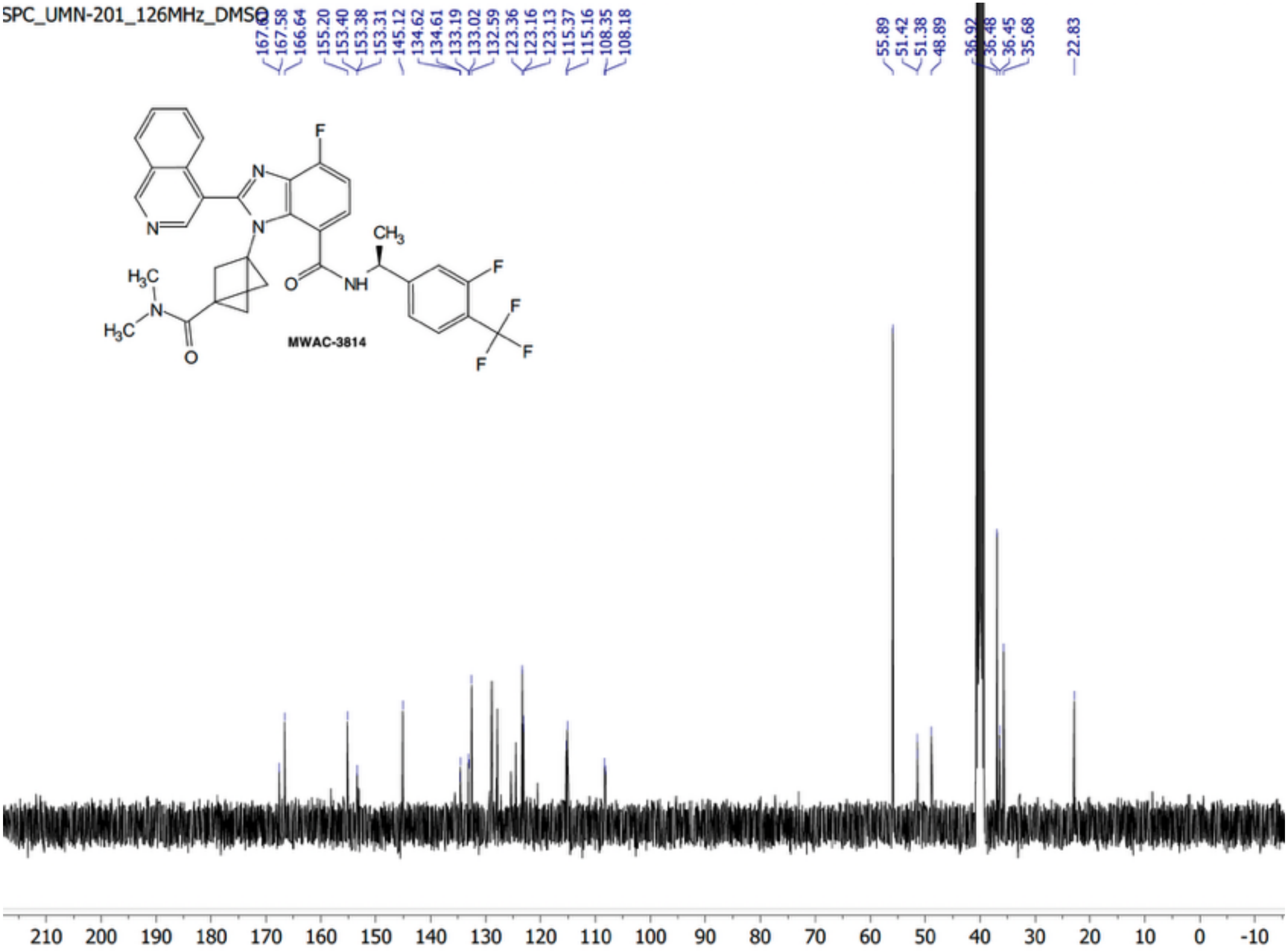

SPC_UMN-201_126MHz_DMSO
167.61
167.58
166.64
155.20
153.40
153.38
153.31
145.12
134.62
134.61
133.19
133.02
132.59
123.36
123.16
123.13
115.37
115.16
108.35
108.18
55.89
51.42
51.38
48.89
36.92
36.48
36.45
35.68
22.83
F
N
N
N
$CH_3$
O
NH
F
F
F
F
$H_3C$
N
$H_3C$
O
MWAC-3814
210 200 190 180 170 160 150 140 130 120 110 100 90 80 70 60 50 40 30 20 10 0 -10

ADT-UMN2-429.1.fid
ADT-UMN2-429
PROTON CDCl3 D:\\ umn 28

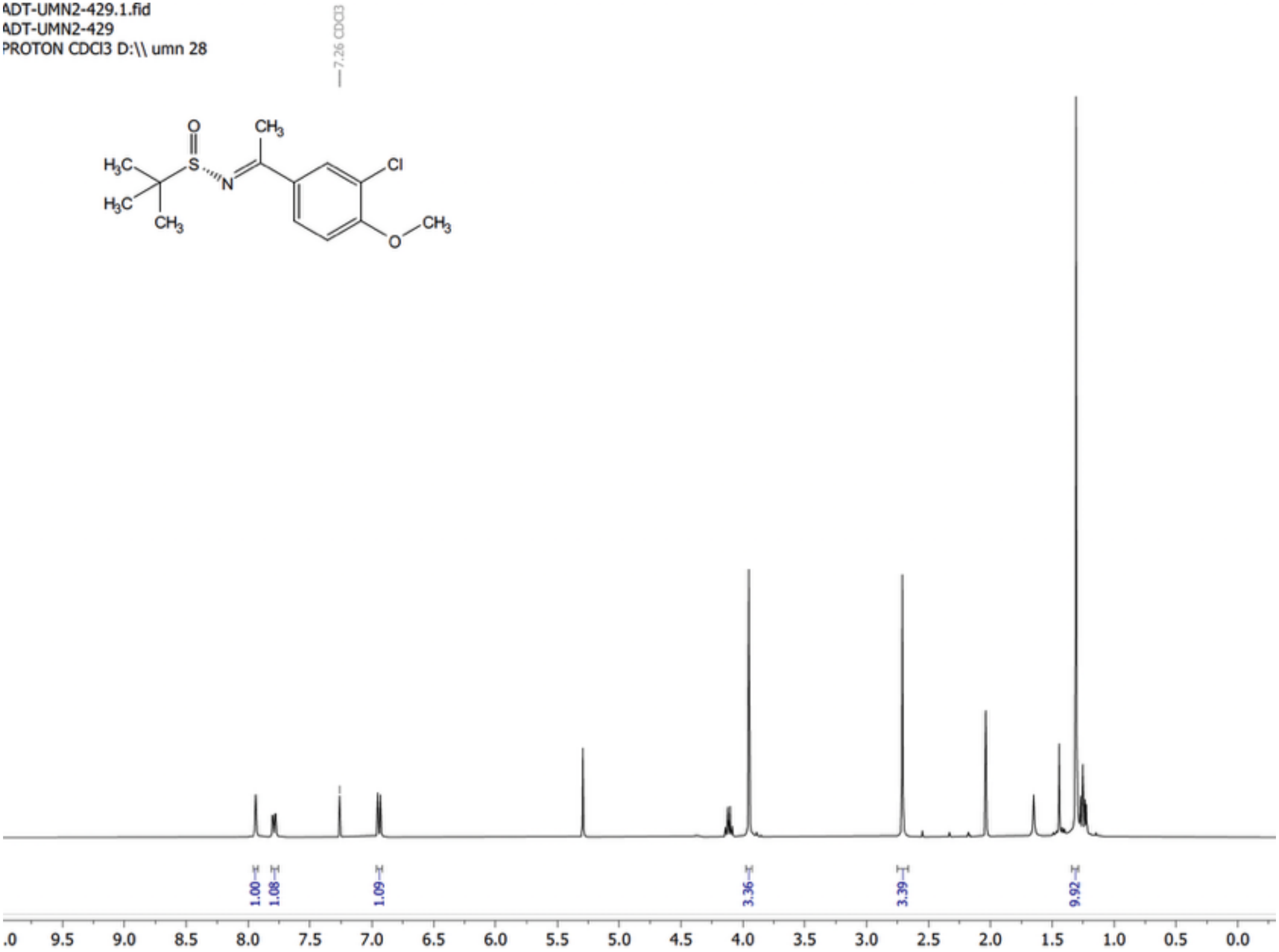

UMN2-435_400MHz_CDCl3

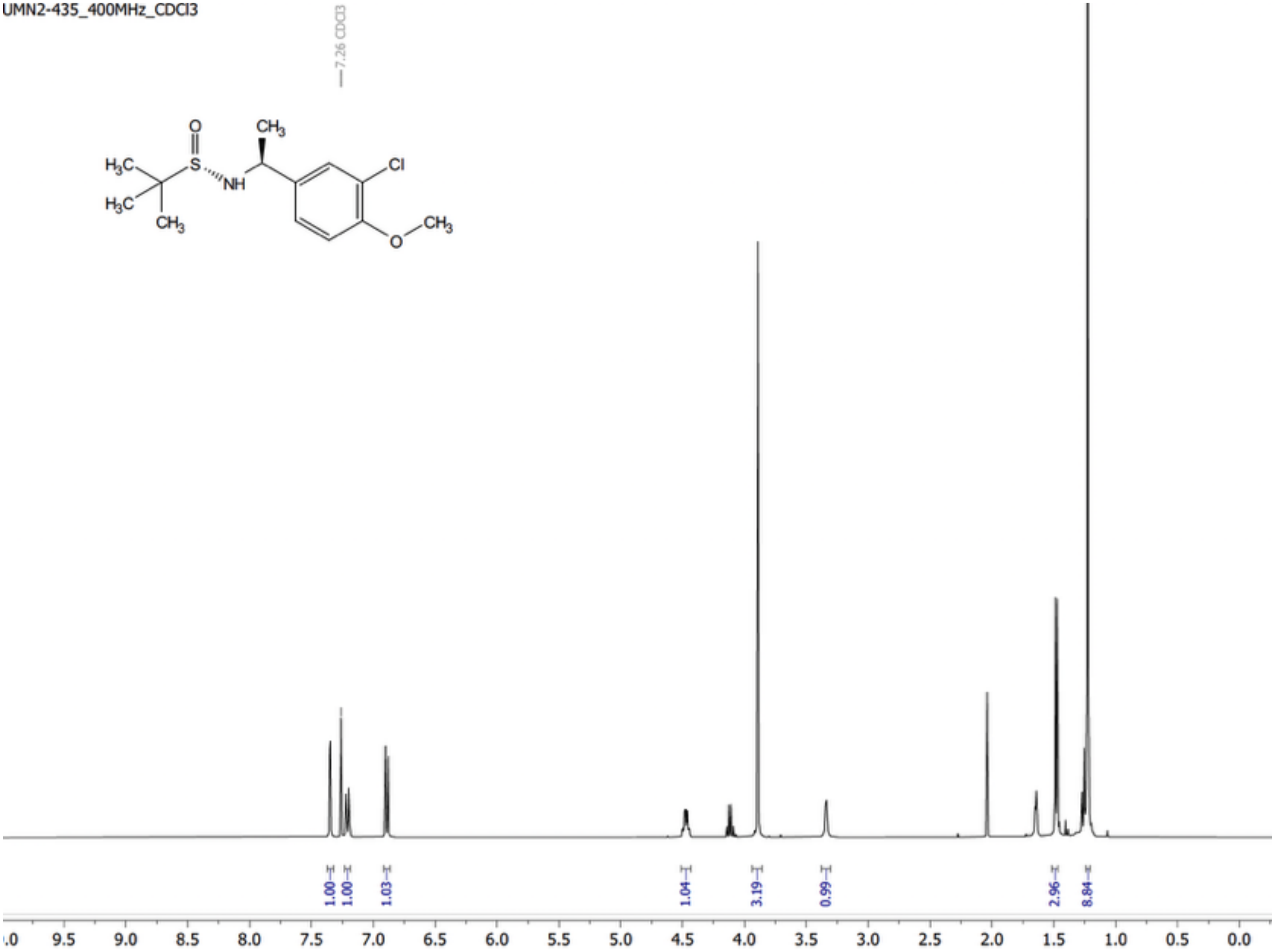

ADT-UMN2-440.1.fid
ADT-UMN2-440
PROTON DMSO D:\\ umn 53

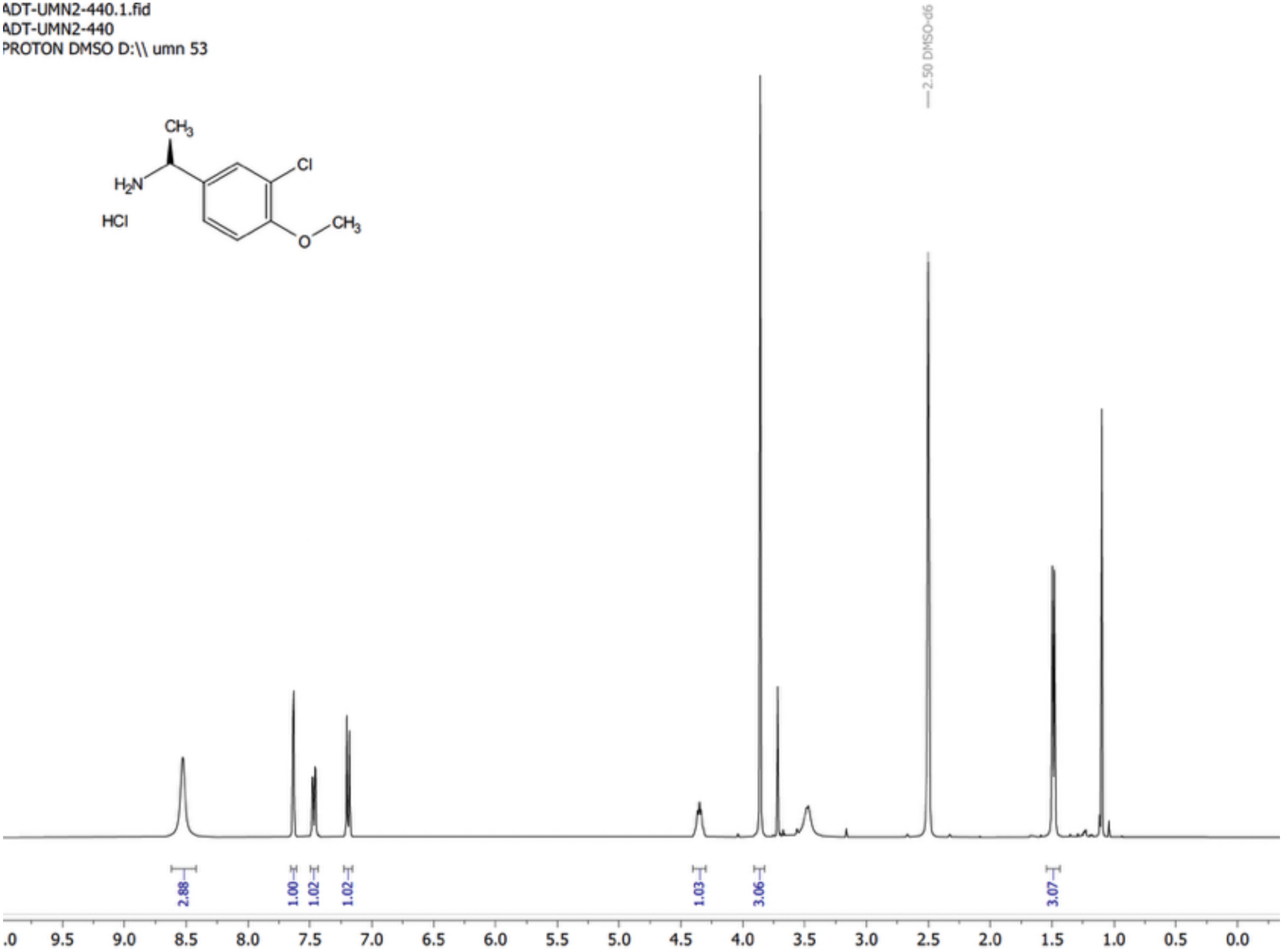

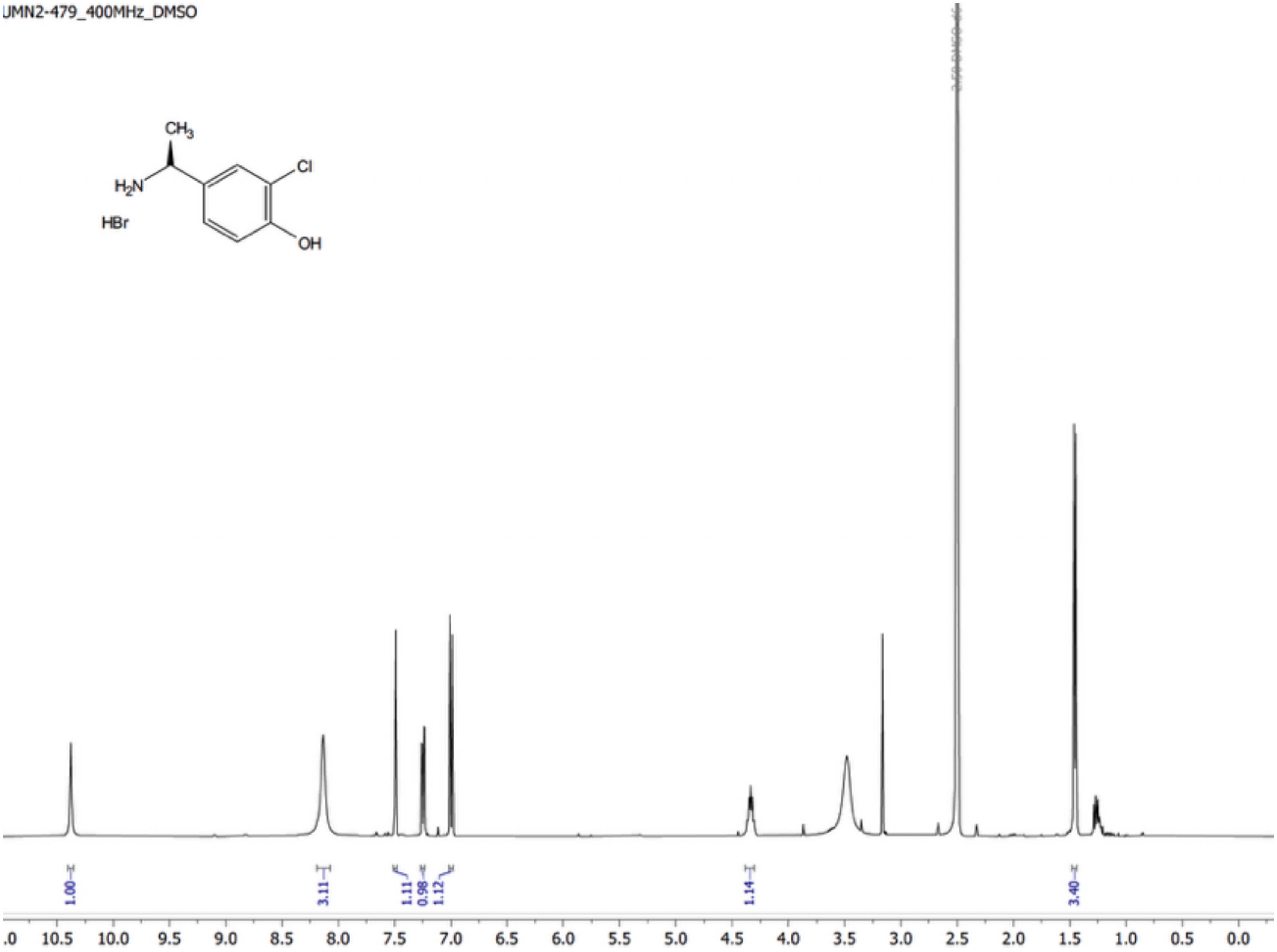

UMN2-479_400MHz_DMSO
$CH_3$
$H_2N$
Cl
OH
HBr
2.50 DMSO-d6
1.00
3.11
1.11
0.98
1.12
1.14
3.40
.0 10.5 10.0 9.5 9.0 8.5 8.0 7.5 7.0 6.5 6.0 5.5 5.0 4.5 4.0 3.5 3.0 2.5 2.0 1.5 1.0 0.5 0.0

JMN2-483_400MHz_CDCl3

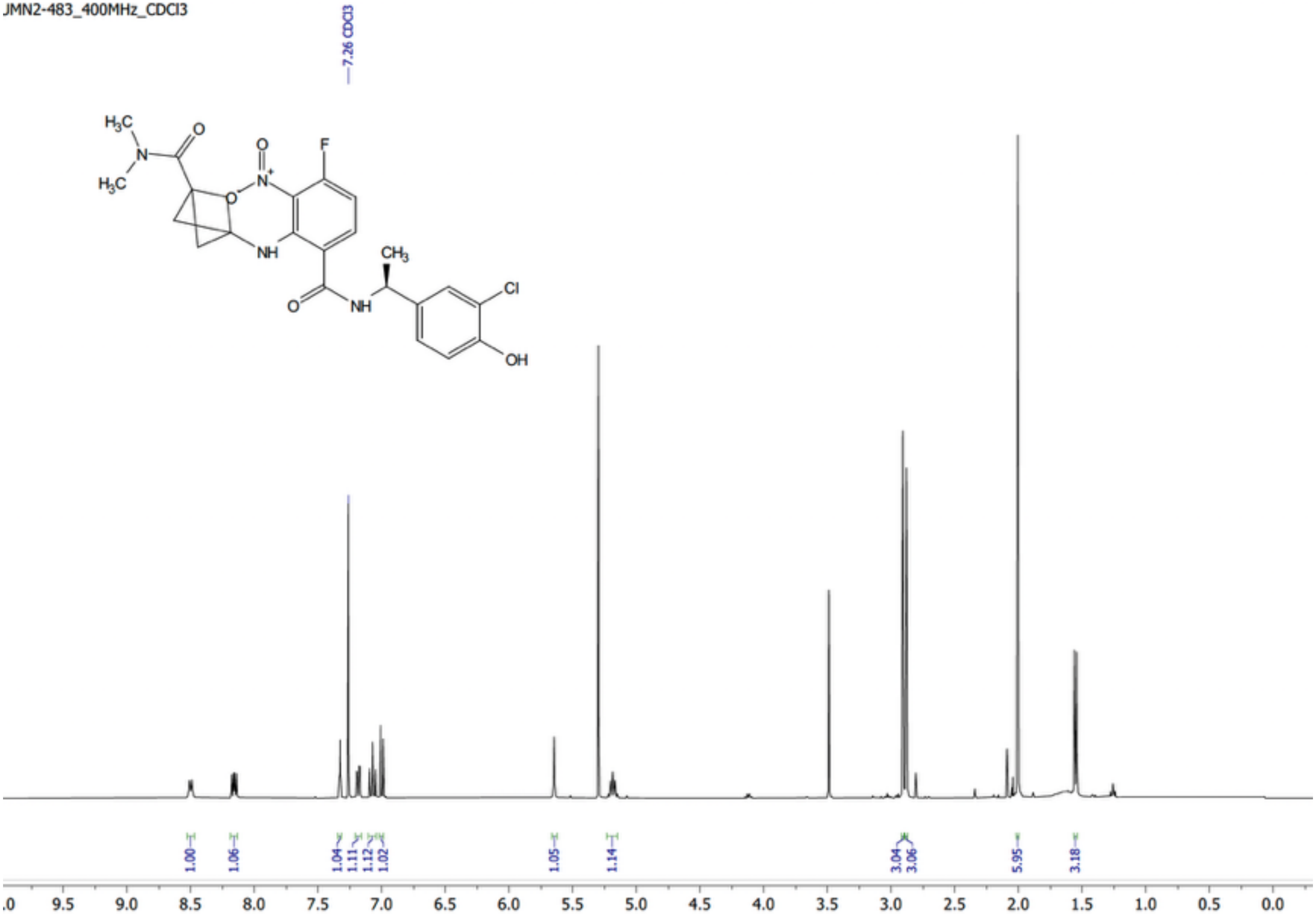

UMN2-488_400MHz_CDCl3

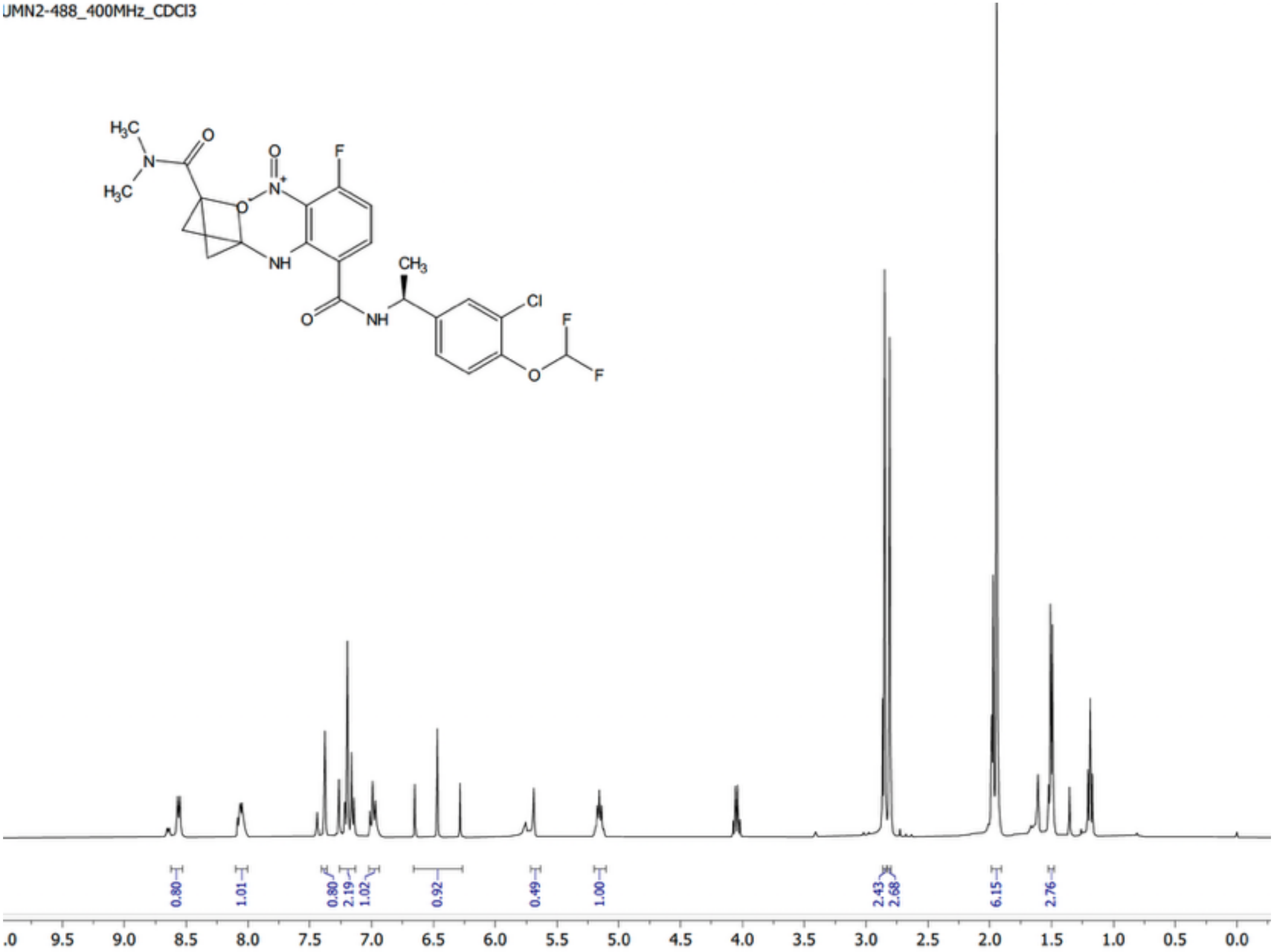

SPC-UMN-202_400MHz_DMSO

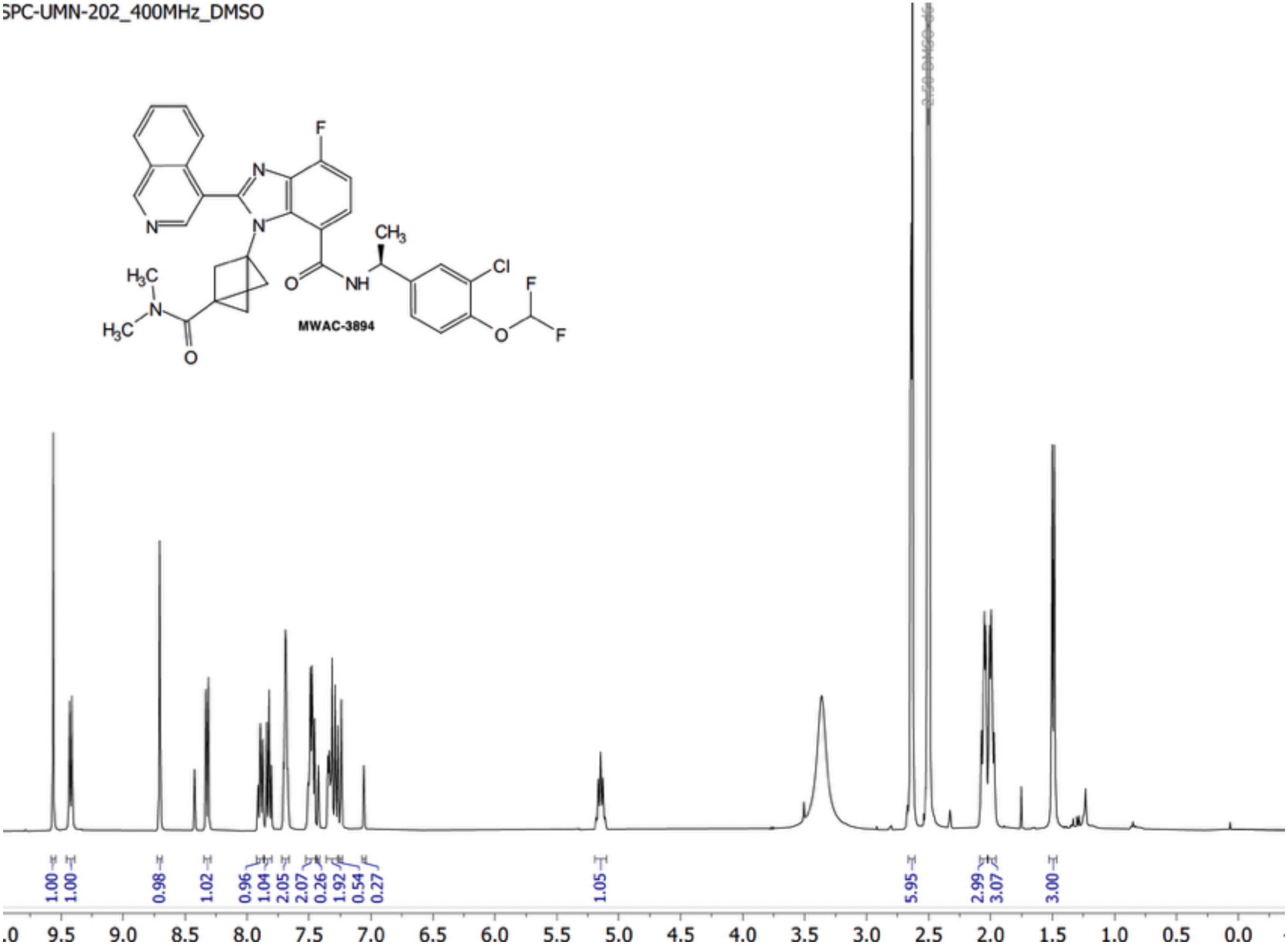

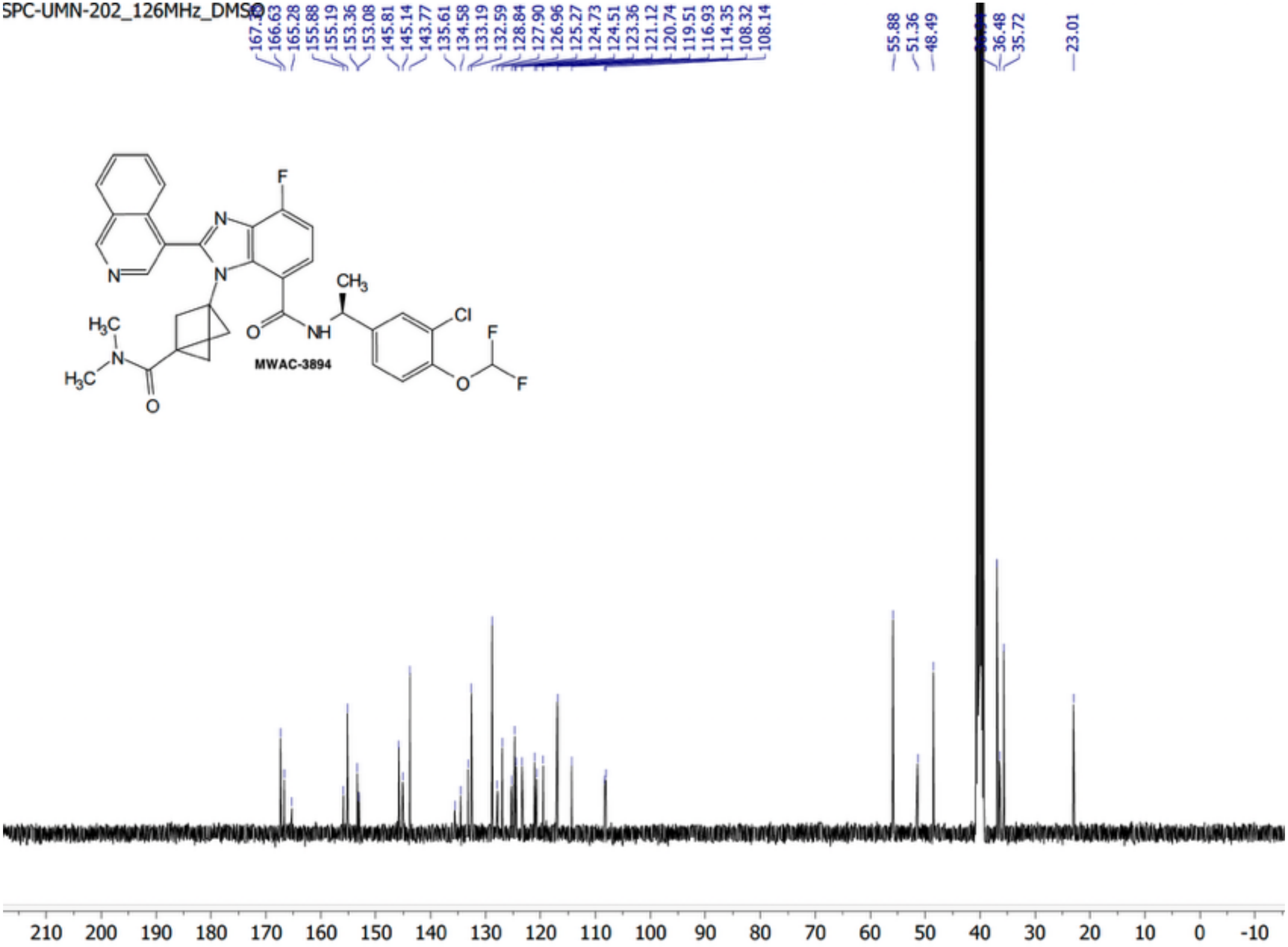

SPC-UMN-202_126MHz_DMSO
167.38
166.63
165.28
155.88
155.19
153.36
153.08
145.81
145.14
143.77
135.61
134.58
133.19
132.59
128.84
127.90
126.96
125.27
124.73
124.51
123.36
121.12
120.74
119.51
116.93
114.35
108.32
108.14
55.88
51.36
48.49
36.94
36.48
35.72
23.01
F
N
N
N
$CH_3$
O
NH
Cl
F
F
O
$H_3C$
$H_3C$
N
O
MWAC-3894
210 200 190 180 170 160 150 140 130 120 110 100 90 80 70 60 50 40 30 20 10 0 -10

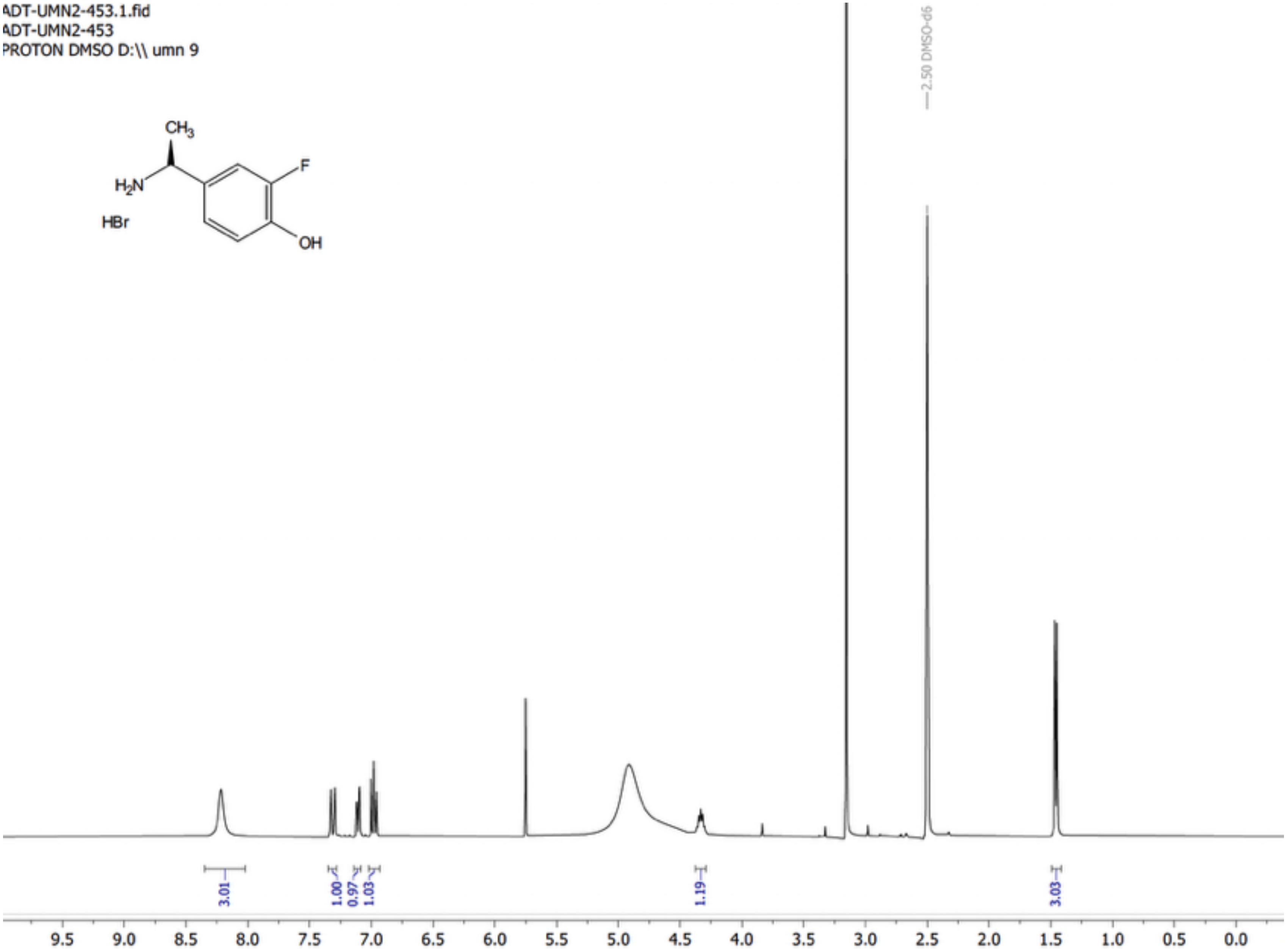

ADT-UMN2-453.1.fid
ADT-UMN2-453
PROTON DMSO D:\\ umn 9
$CH_3$
$H_2N$
F
OH
HBr
2.50 DMSO-d6
3.01
1.00
0.97
1.03
1.19
3.03
9.5 9.0 8.5 8.0 7.5 7.0 6.5 6.0 5.5 5.0 4.5 4.0 3.5 3.0 2.5 2.0 1.5 1.0 0.5 0.0

ADT-UMN2-456.1.fid
ADT-UMN2-456
PROTON CDCl3 D:\\ umn 56

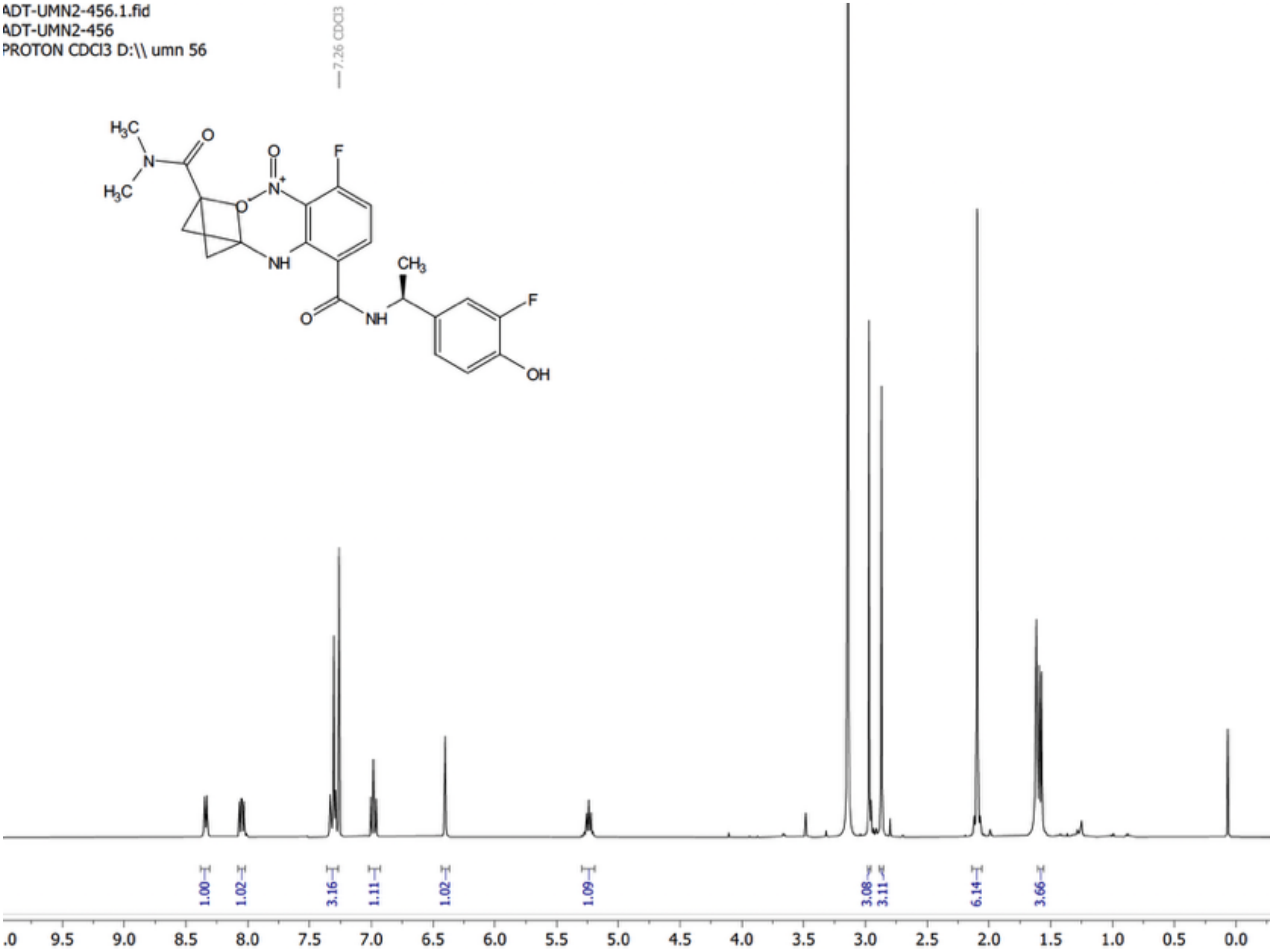

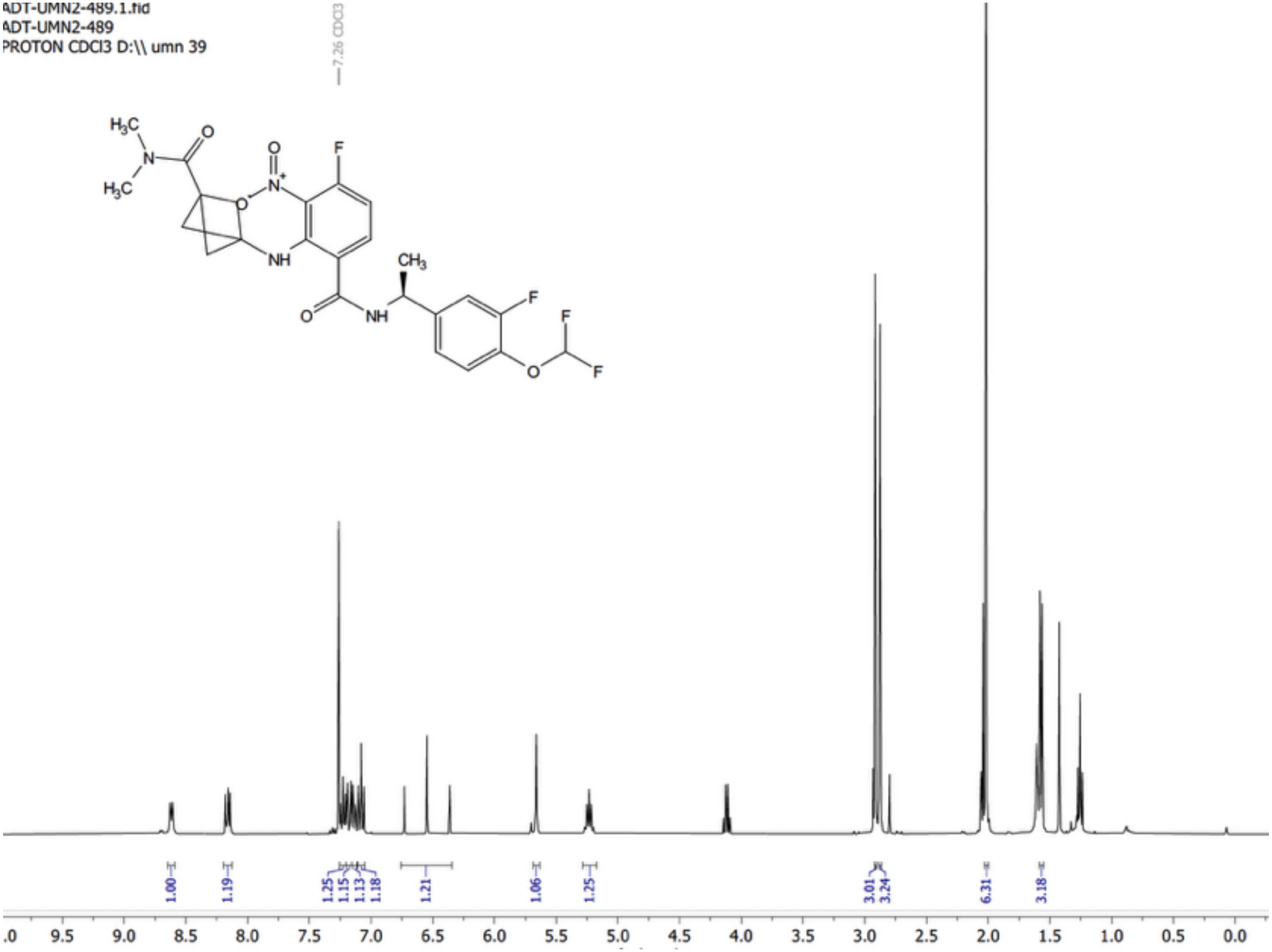

ADT-UMN2-489.1.fid
ADT-UMN2-489
PROTON CDCl3 D:\\ umn 39
7.26 CDCl3
$H_3C$
$H_3C$
N
O
O
$N^+$
$O^-$
F
NH
O
NH
$CH_3$
F
O
F
F
1.00
1.19
1.25
1.15
1.13
1.18
1.21
1.06
1.25
3.01
3.24
6.31
3.18
.0 9.5 9.0 8.5 8.0 7.5 7.0 6.5 6.0 5.5 5.0 4.5 4.0 3.5 3.0 2.5 2.0 1.5 1.0 0.5 0.0

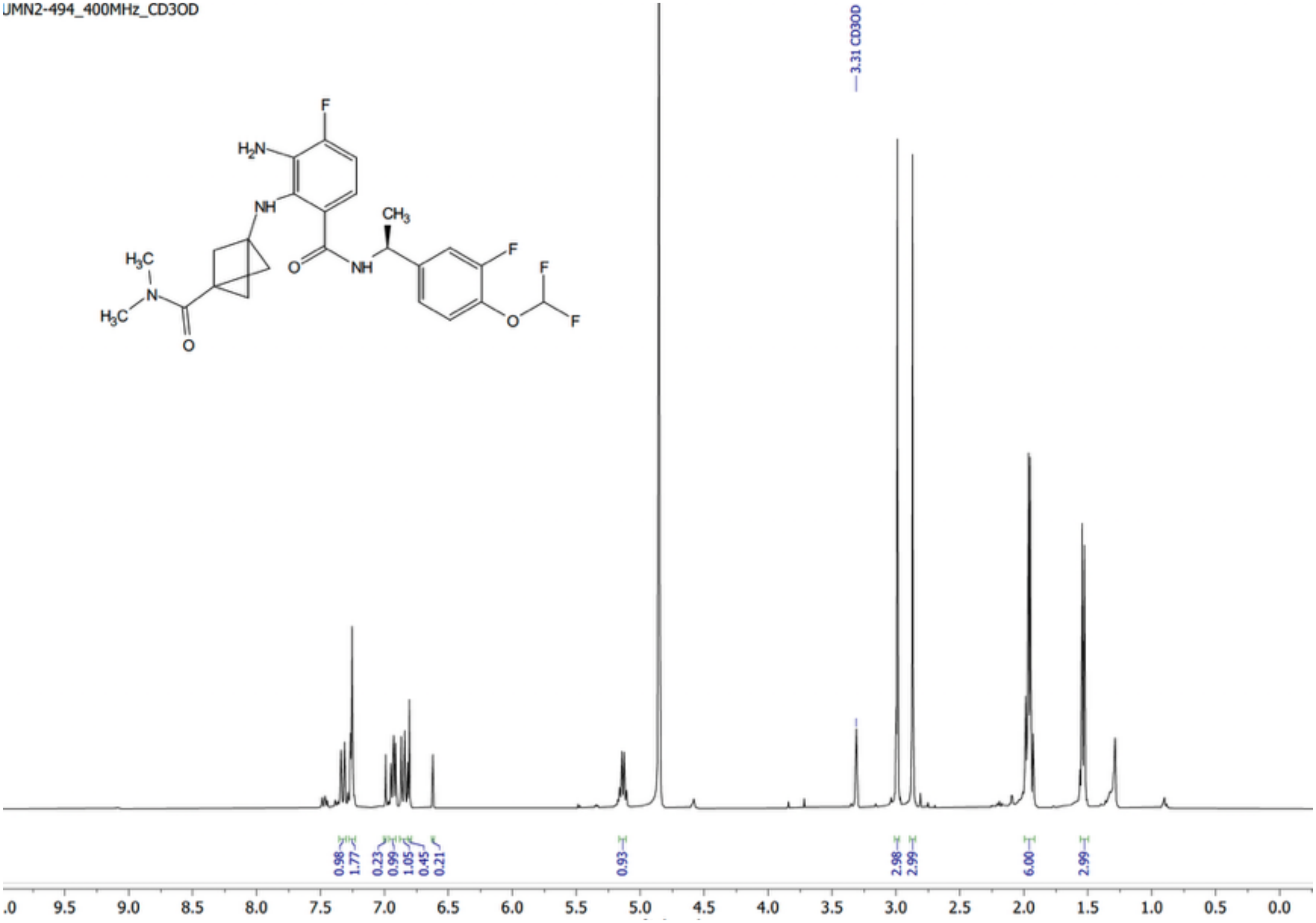

UMN2-494_400MHz_CD3OD
3.31 CD3OD
F
$H_2N$
NH
$CH_3$
O
NH
F
F
O
F
$H_3C$
N
$H_3C$
O
0.98
1.77
0.23
0.99
1.05
0.45
0.21
0.93
2.98
2.99
6.00
2.99
.0 9.5 9.0 8.5 8.0 7.5 7.0 6.5 6.0 5.5 5.0 4.5 4.0 3.5 3.0 2.5 2.0 1.5 1.0 0.5 0.0

SPC-UMN-203_400MHz_DMSO

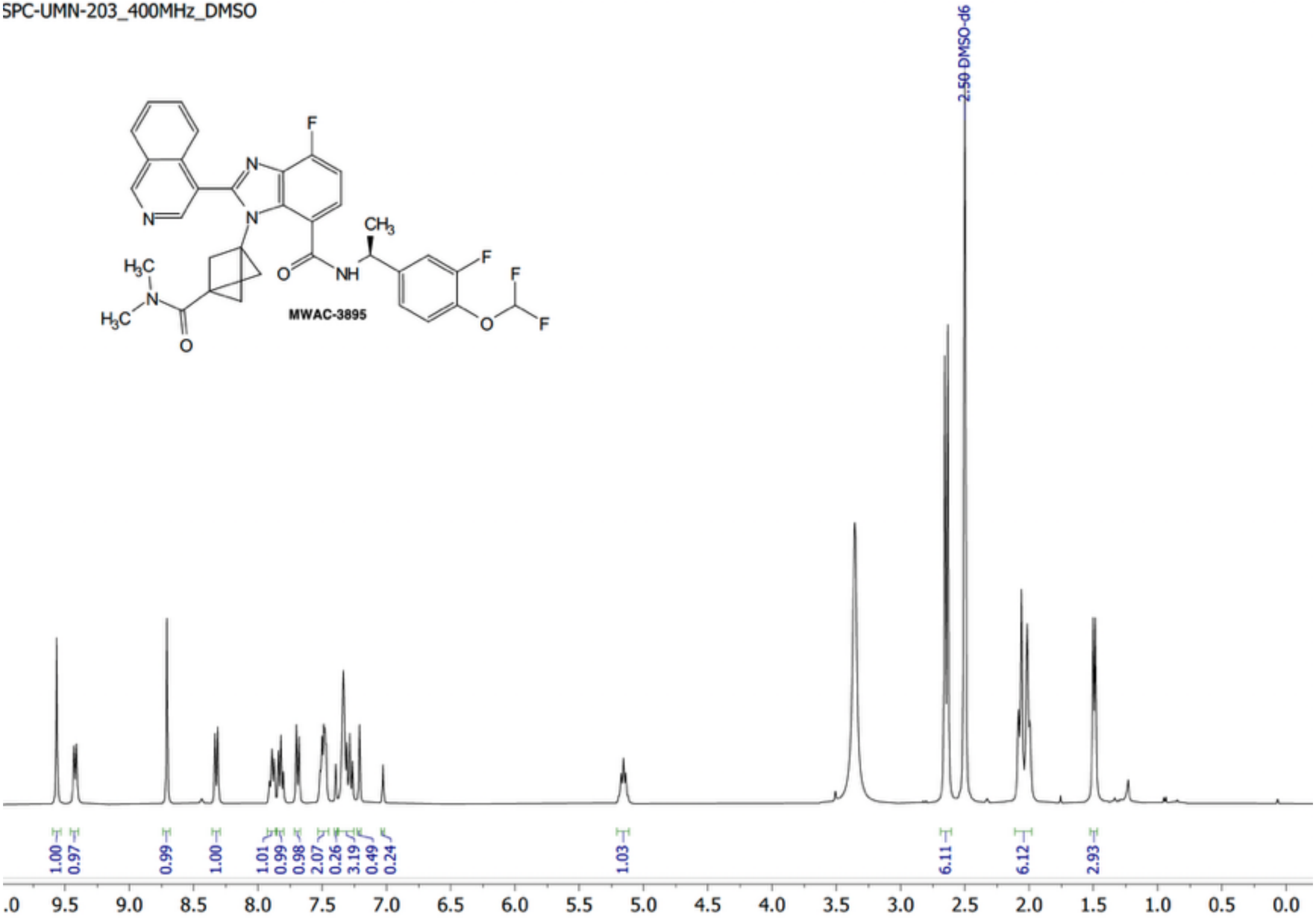

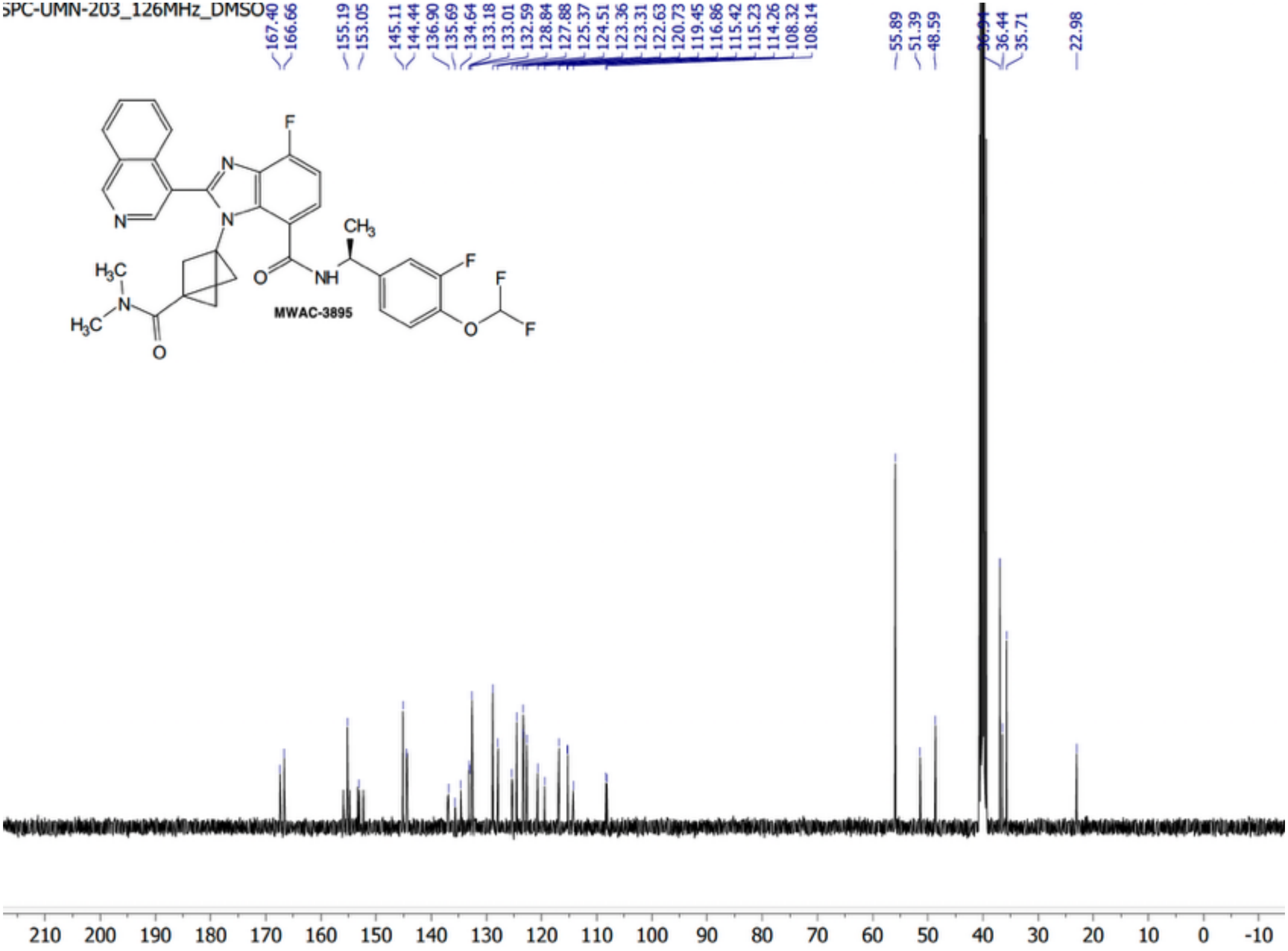

SPC-UMN-203_126MHz_DMSO
167.40
166.66
155.19
153.05
145.11
144.44
136.90
135.69
134.64
133.18
133.01
132.59
128.84
127.88
125.37
124.51
123.36
123.31
122.63
120.73
119.45
116.86
115.42
115.23
114.26
108.32
108.14
55.89
51.39
48.59
36.94
36.44
35.71
22.98
F
N
N
N
$CH_3$
O
NH
F
F
F
O
$H_3C$
N
$H_3C$
O
MWAC-3895
210 200 190 180 170 160 150 140 130 120 110 100 90 80 70 60 50 40 30 20 10 0 -10

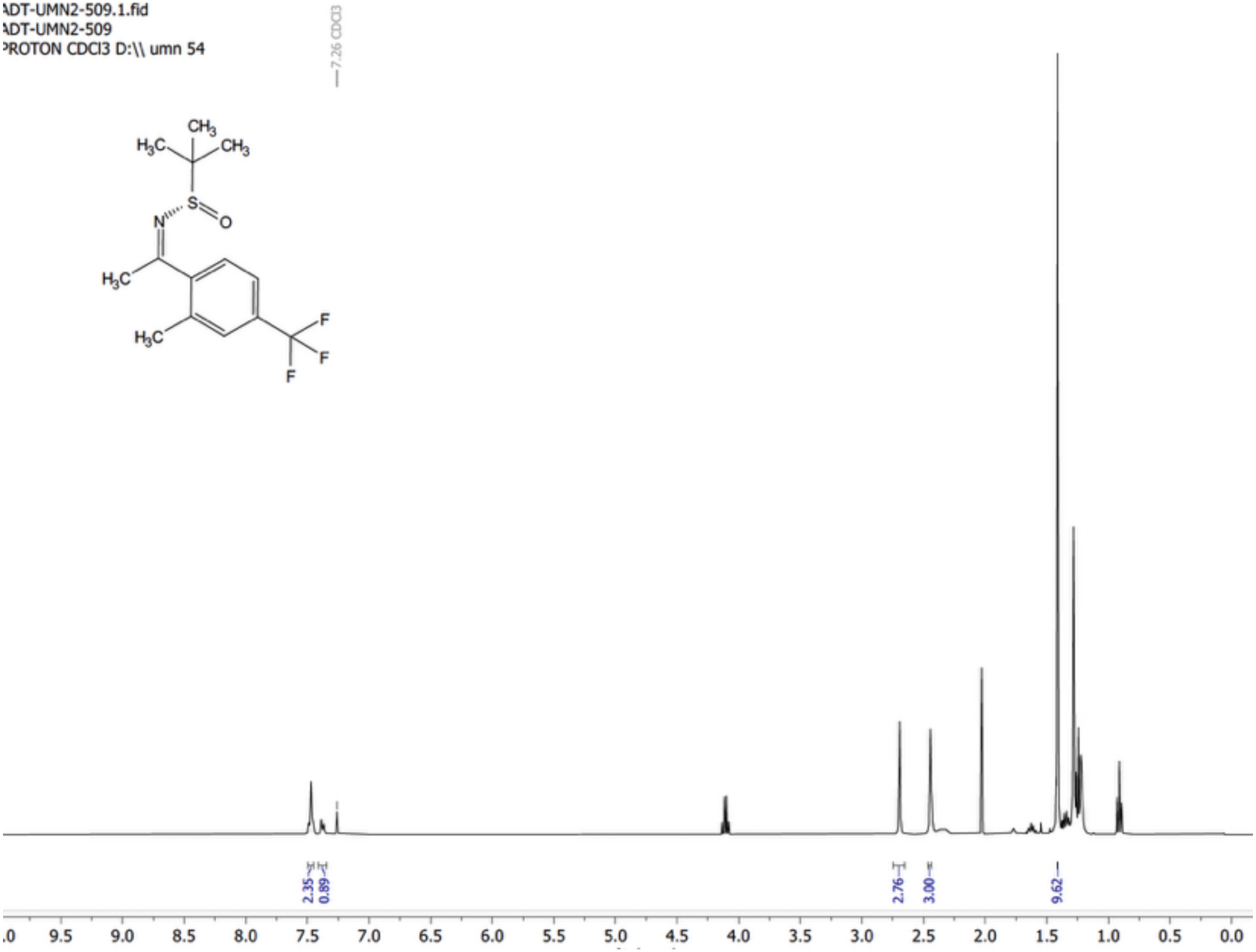

ADT-UMN2-509.1.fid
ADT-UMN2-509
PROTON CDCl3 D:\\ umn 54
7.26 CDCl3
$CH_3$
$H_3C$
$CH_3$
S
N
O
$H_3C$
$H_3C$
F
F
F
2.35
0.89
2.76
3.00
9.62
.0 9.5 9.0 8.5 8.0 7.5 7.0 6.5 6.0 5.5 5.0 4.5 4.0 3.5 3.0 2.5 2.0 1.5 1.0 0.5 0.0

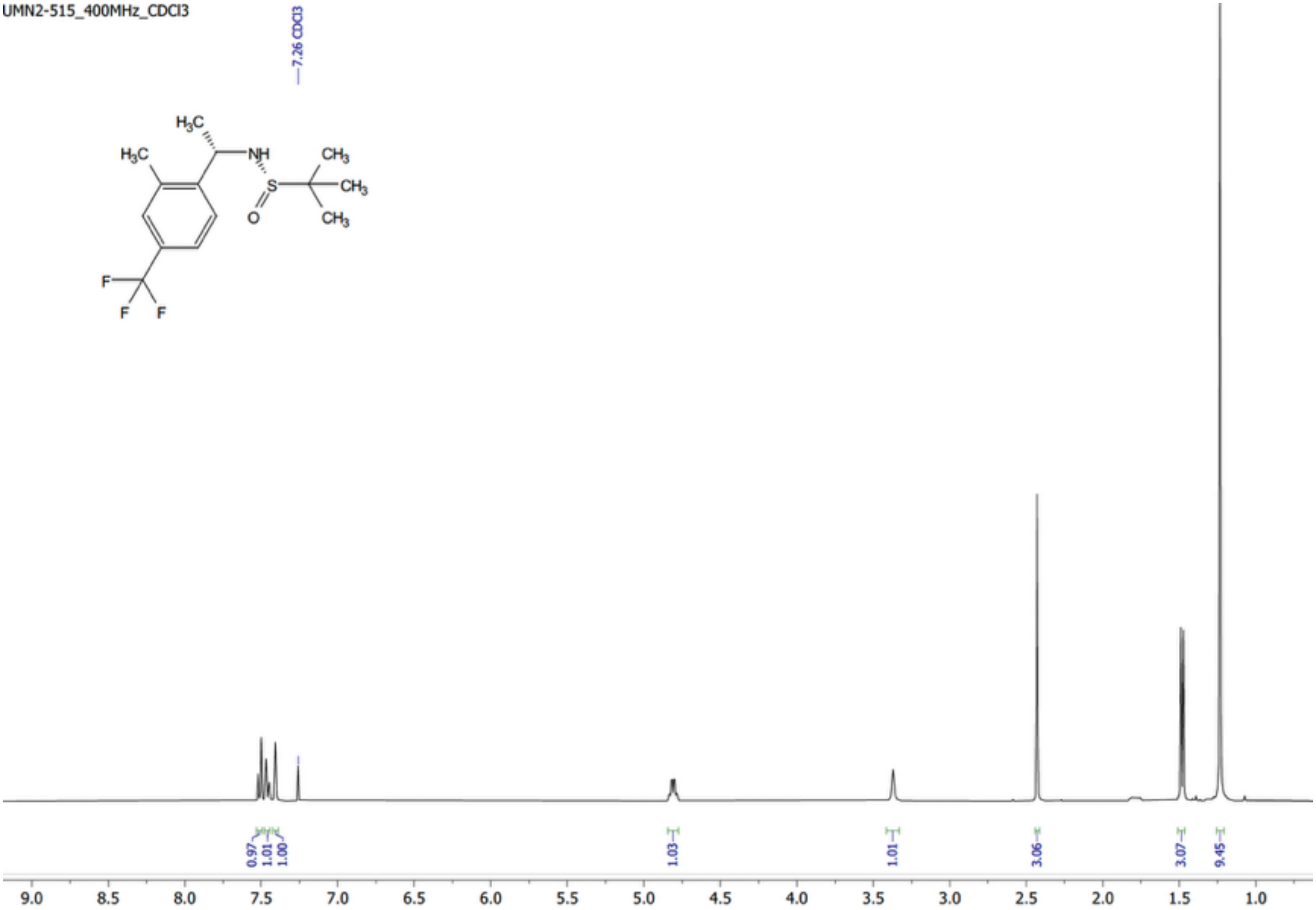

UMN2-515_400MHz_CDCl3
7.26 CDCl3
$H_3C$
$H_3C$
NH
$CH_3$
S
$CH_3$
O
$CH_3$
F
F
F
0.97
1.01
1.00
1.03
1.01
3.06
3.07
9.45
9.0 8.5 8.0 7.5 7.0 6.5 6.0 5.5 5.0 4.5 4.0 3.5 3.0 2.5 2.0 1.5 1.0

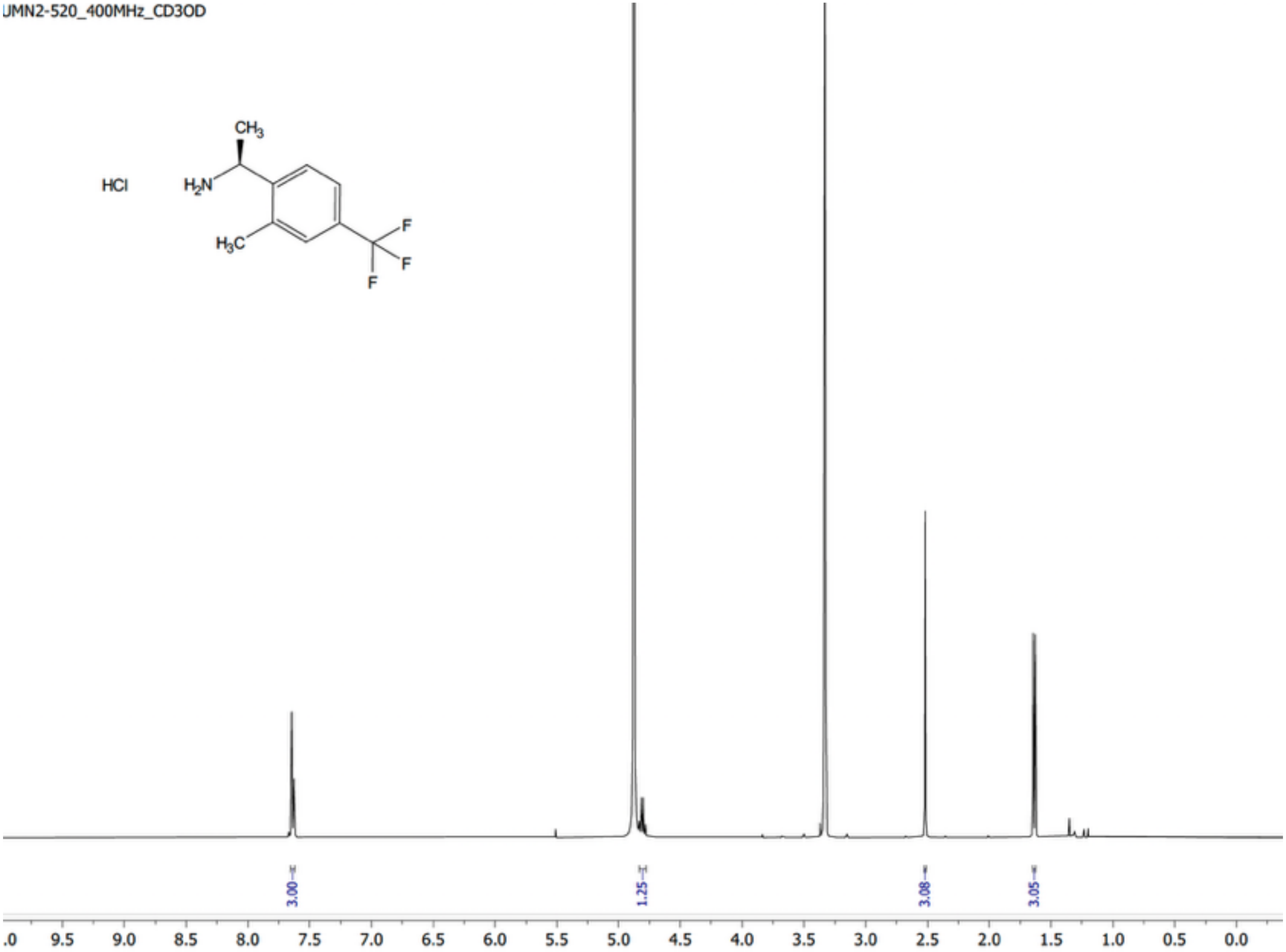

UMN2-520_400MHz_CD3OD
HCl
$CH_3$
$H_2N$
$H_3C$
F
F
F
3.00
1.25
3.08
3.05
.0 9.5 9.0 8.5 8.0 7.5 7.0 6.5 6.0 5.5 5.0 4.5 4.0 3.5 3.0 2.5 2.0 1.5 1.0 0.5 0.0

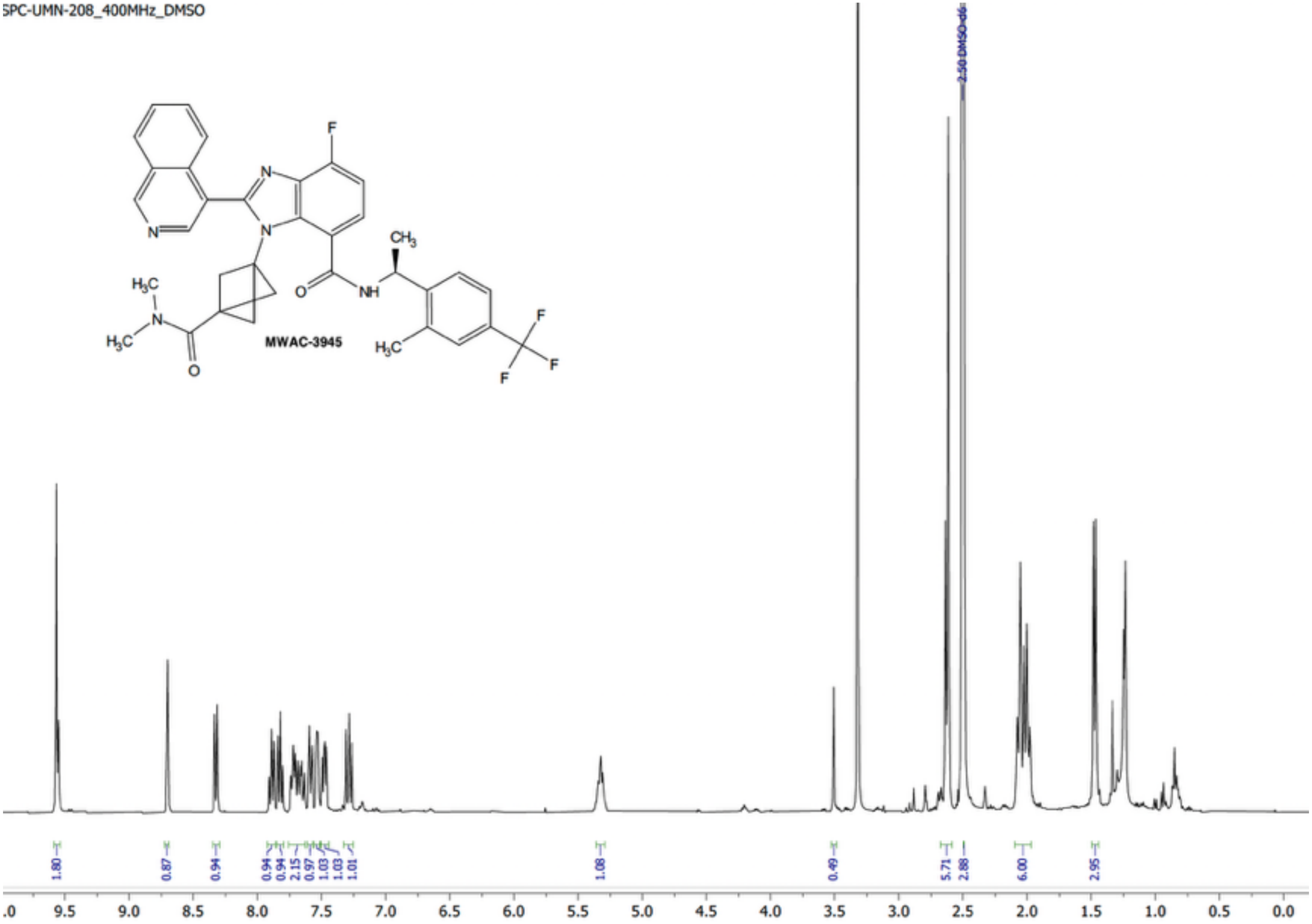

SPC-UMN-208_400MHz_DMSO
2.50 DMSO-d6
F
N
N
N
O
NH
$CH_3$
$H_3C$
$H_3C$
N
O
$H_3C$
F
F
F
MWAC-3945
1.80
0.87
0.94
0.94
0.94
2.15
0.97
1.03
1.03
1.01
1.08
0.49
5.71
2.88
6.00
2.95
.0
9.5
9.0
8.5
8.0
7.5
7.0
6.5
6.0
5.5
5.0
4.5
4.0
3.5
3.0
2.5
2.0
1.5
1.0
0.5
0.0

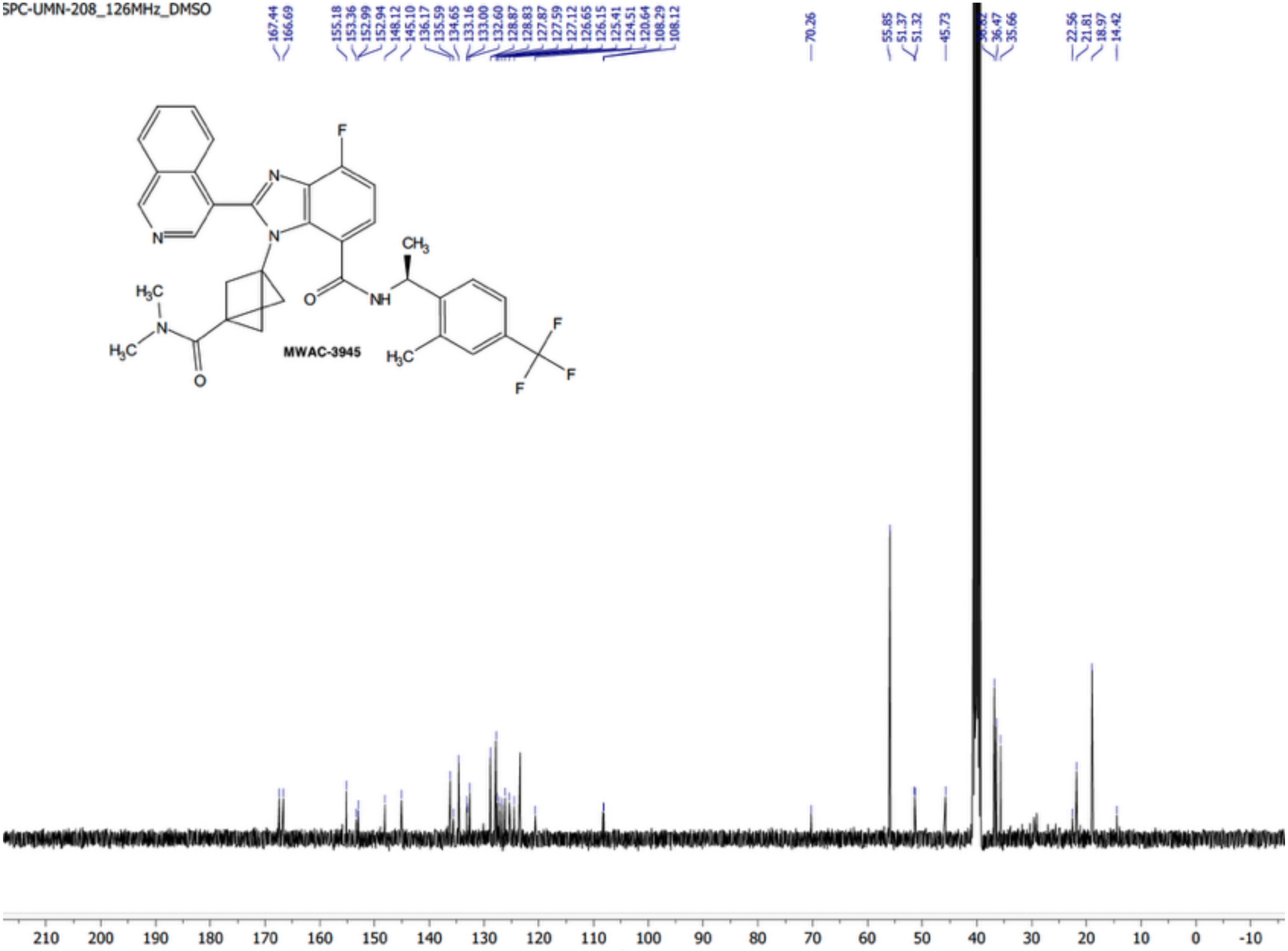

SPC-UMN-208_126MHz_DMSO
167.44
166.69
155.18
153.36
152.99
152.94
148.12
145.10
136.17
135.59
134.65
133.16
133.00
132.60
128.87
128.83
127.87
127.59
127.12
126.65
126.15
125.41
124.51
120.64
108.29
108.12
70.26
55.85
51.37
51.32
45.73
36.82
36.47
35.66
22.56
21.81
18.97
14.42
F
N
N
N
$CH_3$
O
NH
$H_3C$
N
$H_3C$
O
$H_3C$
F
F
F
MWAC-3945
210 200 190 180 170 160 150 140 130 120 110 100 90 80 70 60 50 40 30 20 10 0 -10

DDA-UMN1-390.1.fid
DDA-UMN1-390
PROTON CDCl3 D:\\ umn 33

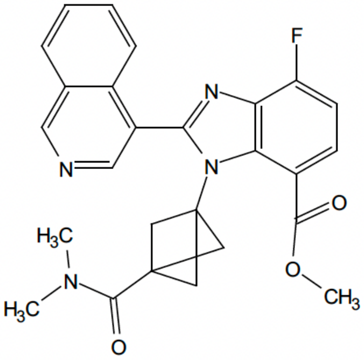


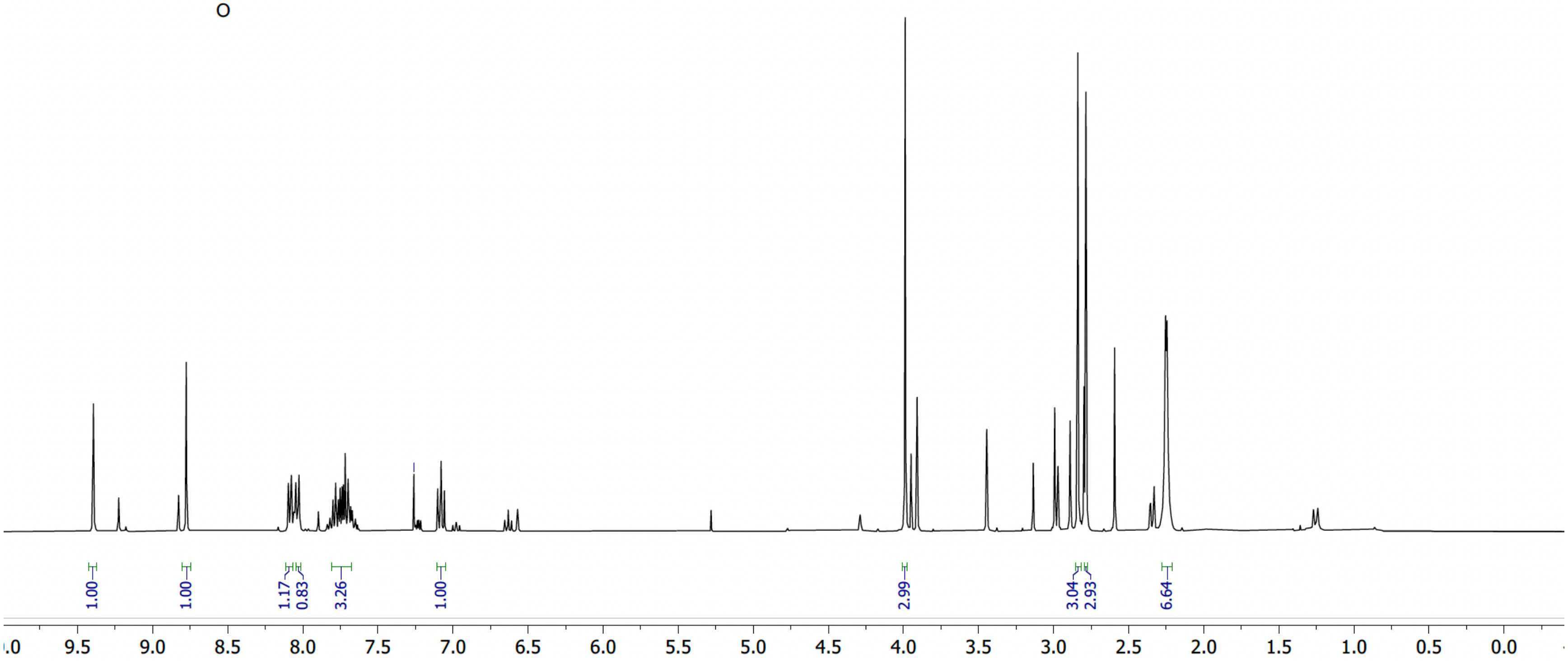

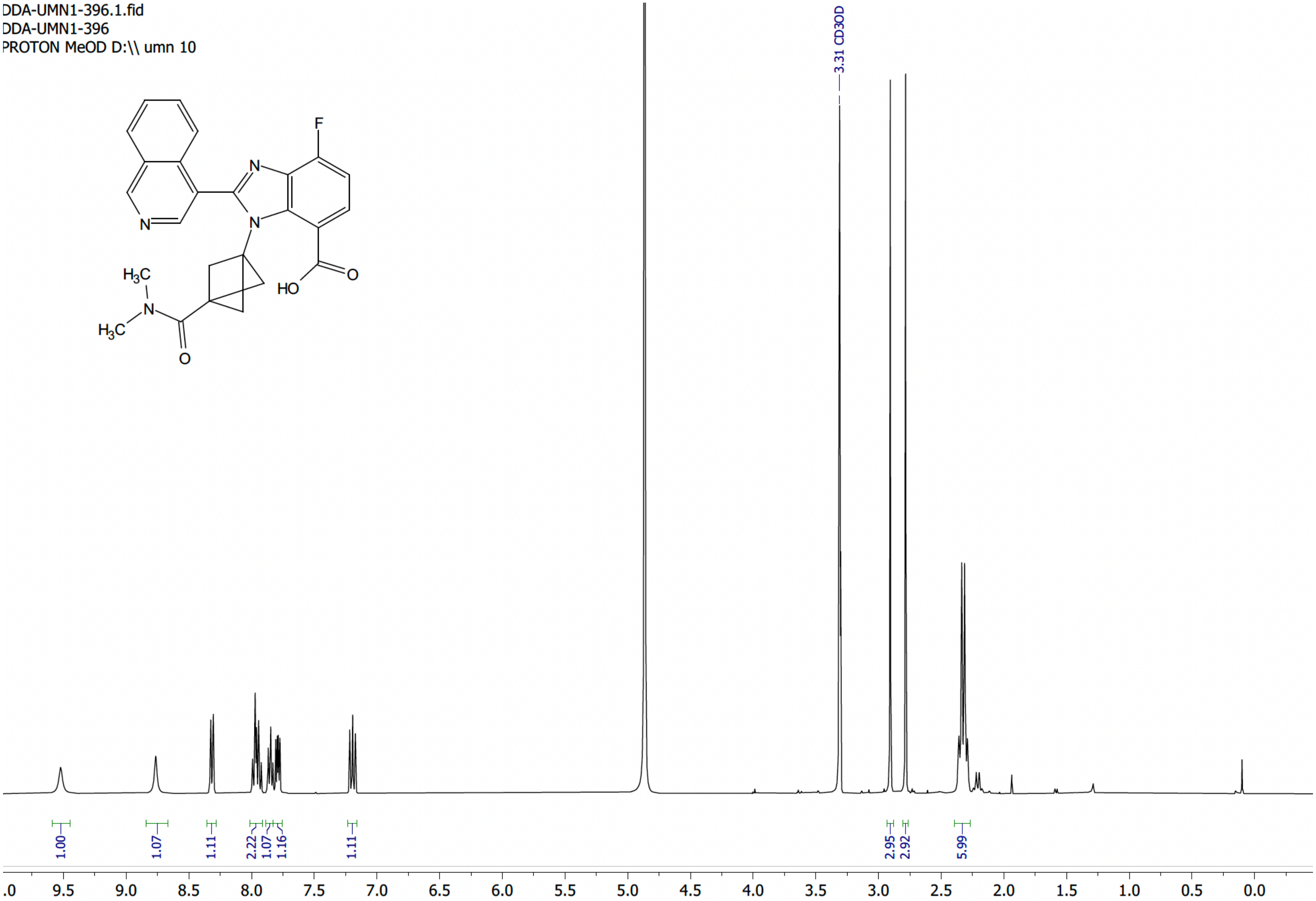

DDA-UMN1-396.1.fid
DDA-UMN1-396
PROTON MeOD D:\\ umn 10
F
N
N
N
$H_3C$
N
$H_3C$
O
HO
O
3.31 CD3OD
1.00
1.07
1.11
2.22
1.07
1.16
1.11
2.95
2.92
5.99
.0 9.5 9.0 8.5 8.0 7.5 7.0 6.5 6.0 5.5 5.0 4.5 4.0 3.5 3.0 2.5 2.0 1.5 1.0 0.5 0.0

SPC-UMN-174_400MHz_DMSO

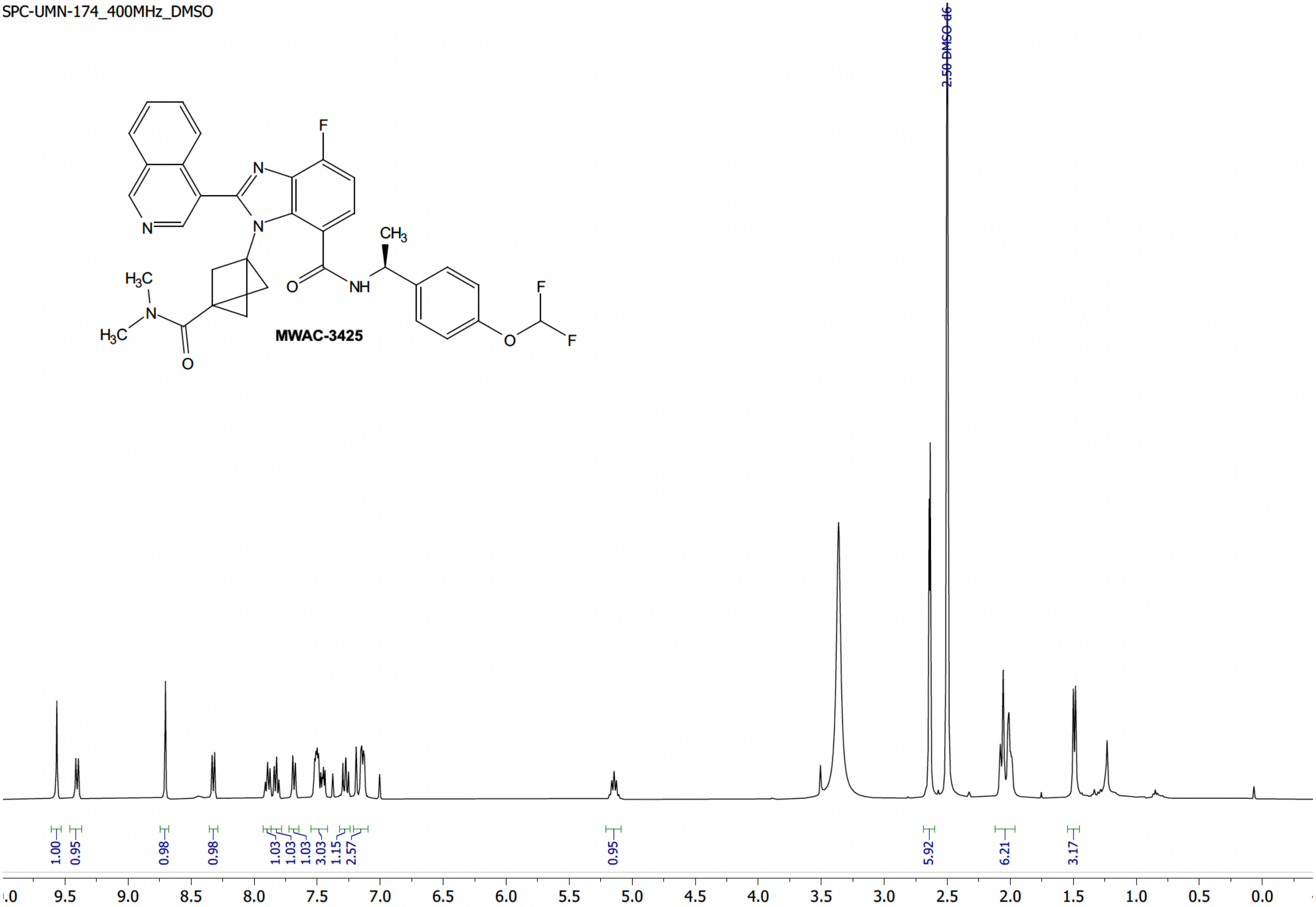

SPC-UMN-174_126MHz_DMSO

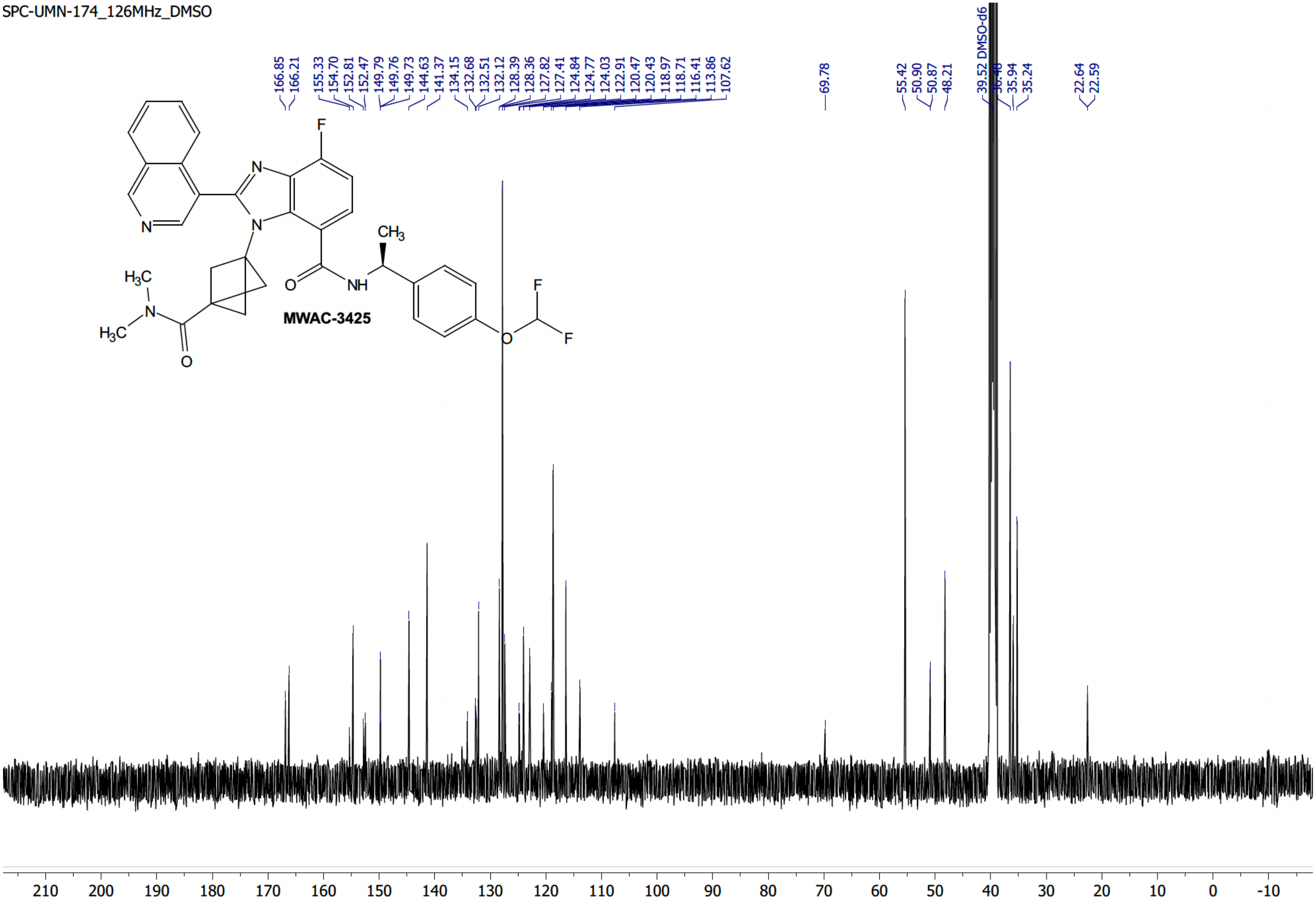

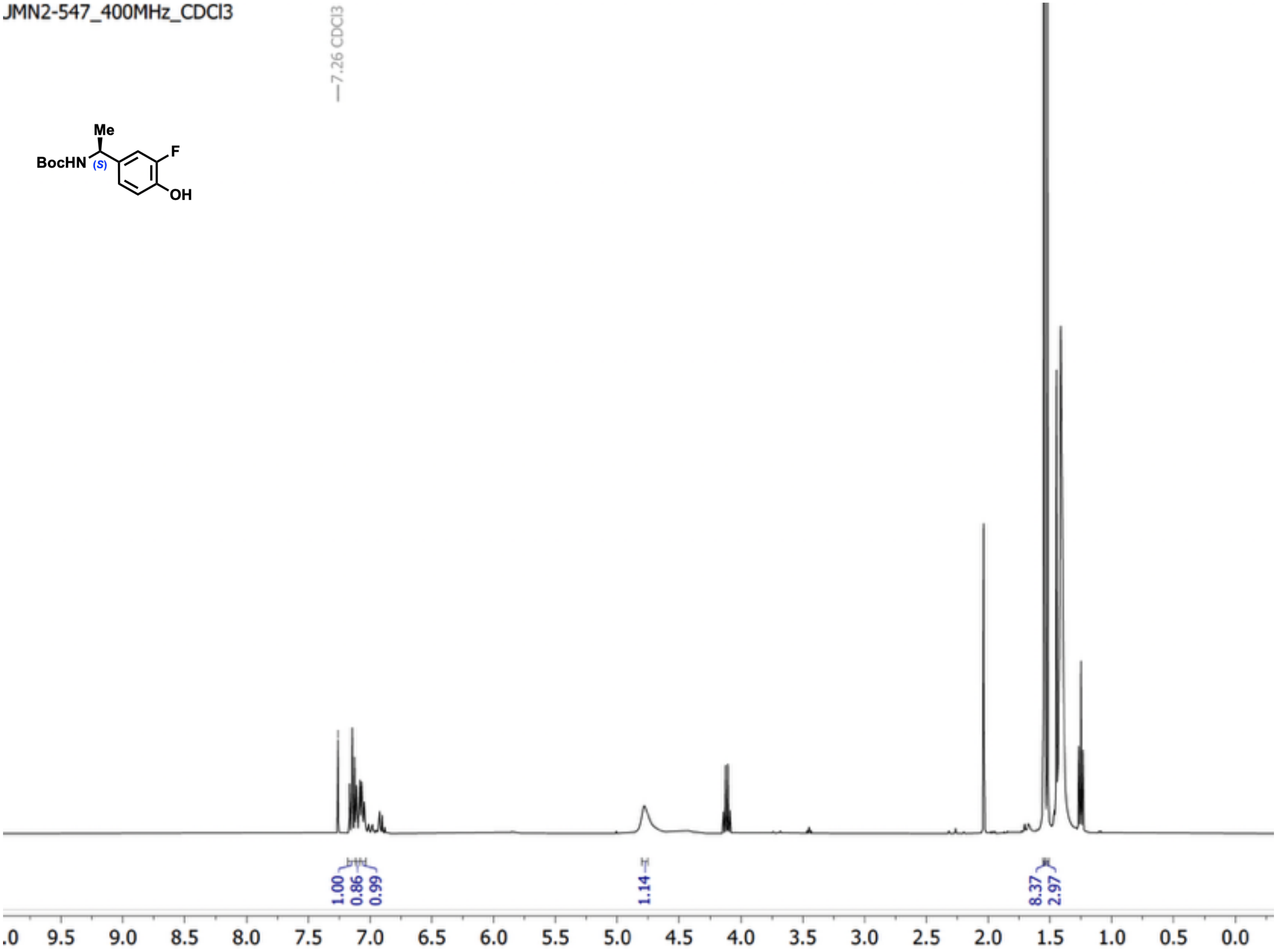

JMN2-547_400MHz_CDCl3
—7.26 CDCl3
Me
BocHN
(S)
F
OH
1.00
0.86
0.99
1.14
8.37
2.97
.0 9.5 9.0 8.5 8.0 7.5 7.0 6.5 6.0 5.5 5.0 4.5 4.0 3.5 3.0 2.5 2.0 1.5 1.0 0.5 0.0

DDA-UMN1-718.1.fid
DDA-UMN1-718
PROTON CDCl3 D:\\ umn 29

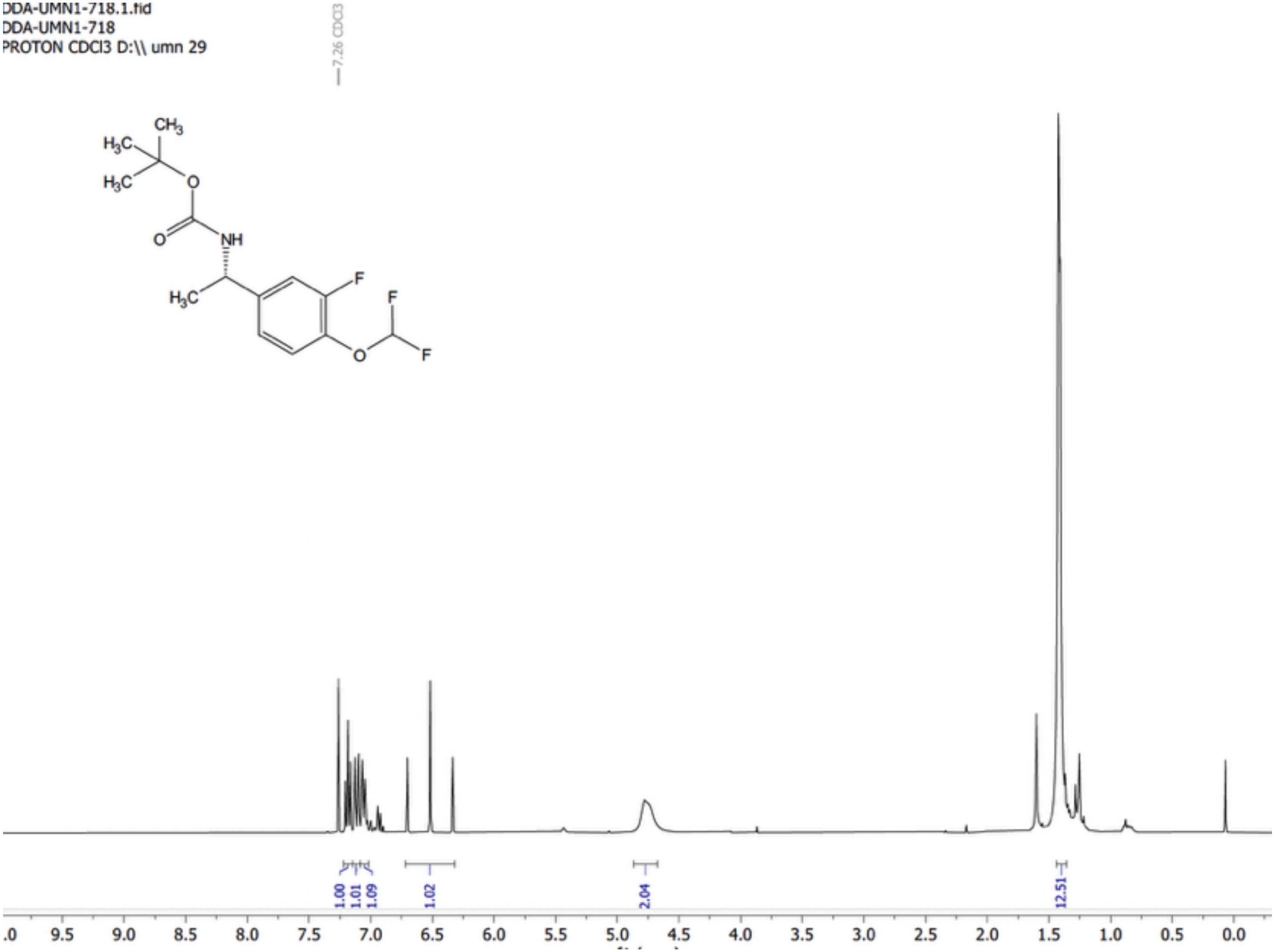

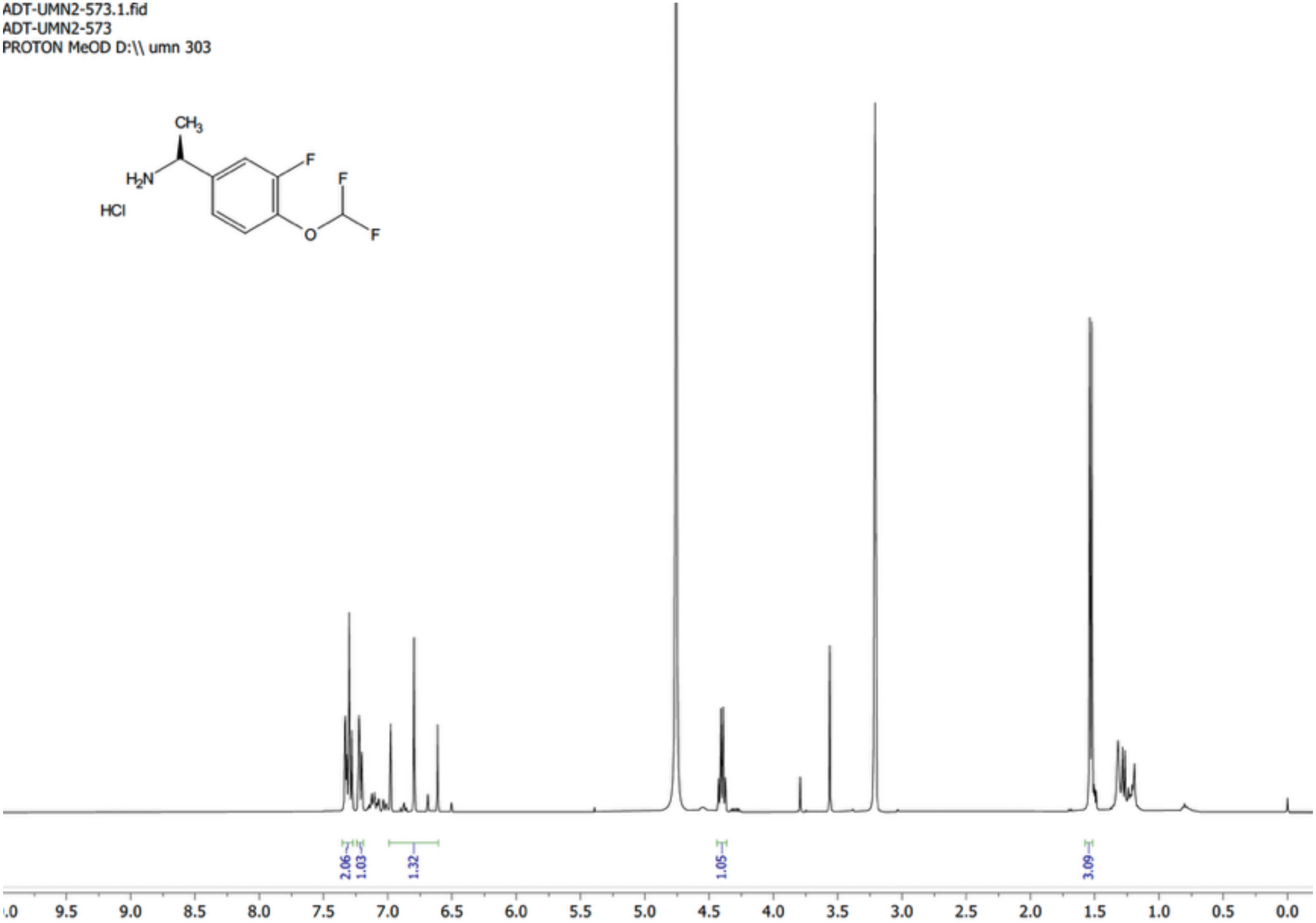

ADT-UMN2-573.1.fid
ADT-UMN2-573
PROTON MeOD D:\\ umn 303
$CH_3$
$H_2N$
HCl
F
F
O
F
2.06
1.03
1.32
1.05
3.09
.0 9.5 9.0 8.5 8.0 7.5 7.0 6.5 6.0 5.5 5.0 4.5 4.0 3.5 3.0 2.5 2.0 1.5 1.0 0.5 0.0

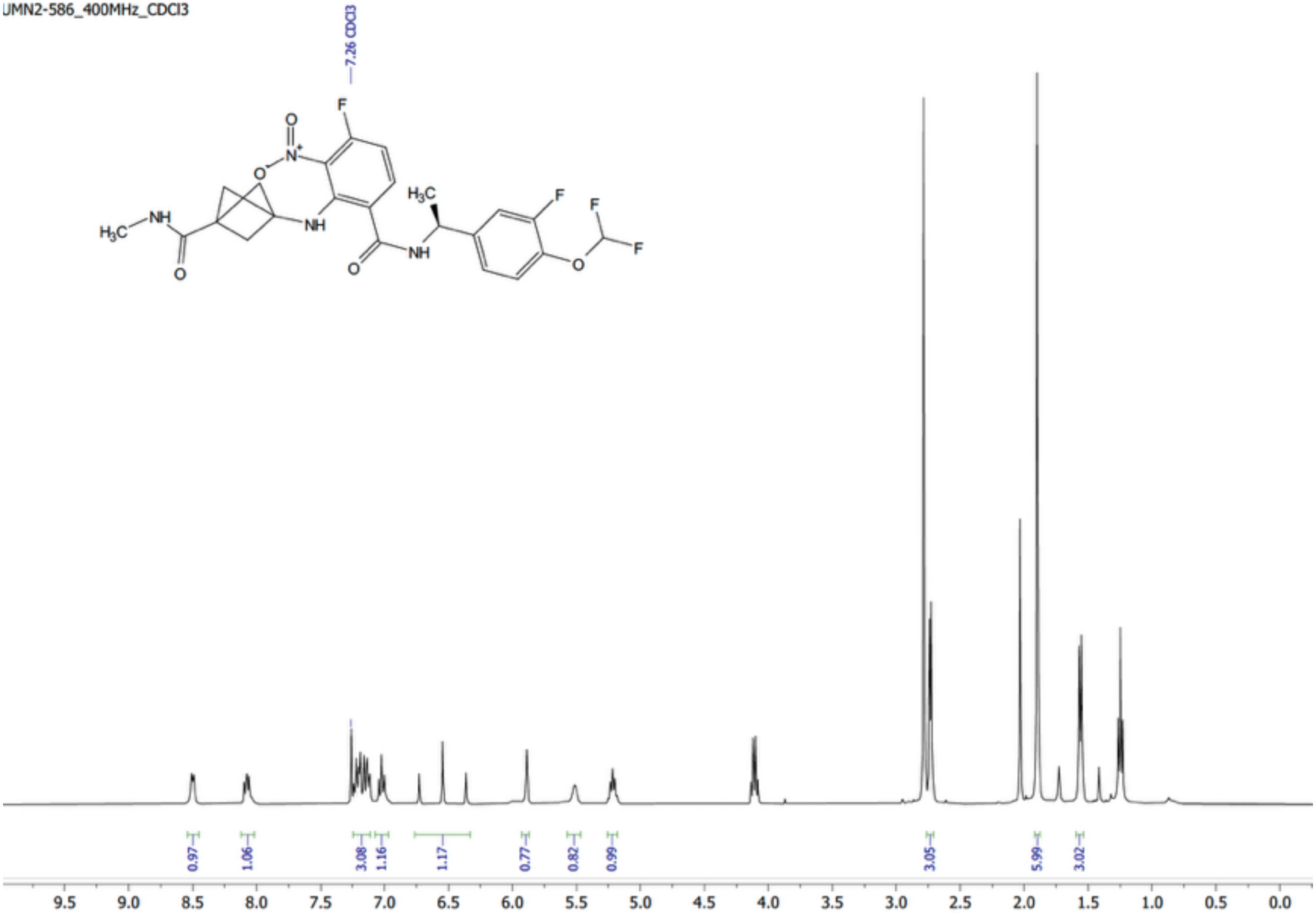

UMN2-586_400MHz_CDCl3
7.26 CDCl3
F
O
N+
O-
NH
H3C
NH
O
O
NH
H3C
F
F
F
O
0.97
1.06
3.08
1.16
1.17
0.77
0.82
0.99
3.05
5.99
3.02
9.5 9.0 8.5 8.0 7.5 7.0 6.5 6.0 5.5 5.0 4.5 4.0 3.5 3.0 2.5 2.0 1.5 1.0 0.5 0.0

ADT-UMN2-589.1.fid
ADT-UMN2-589
PROTON MeOD D:\\ umn 36

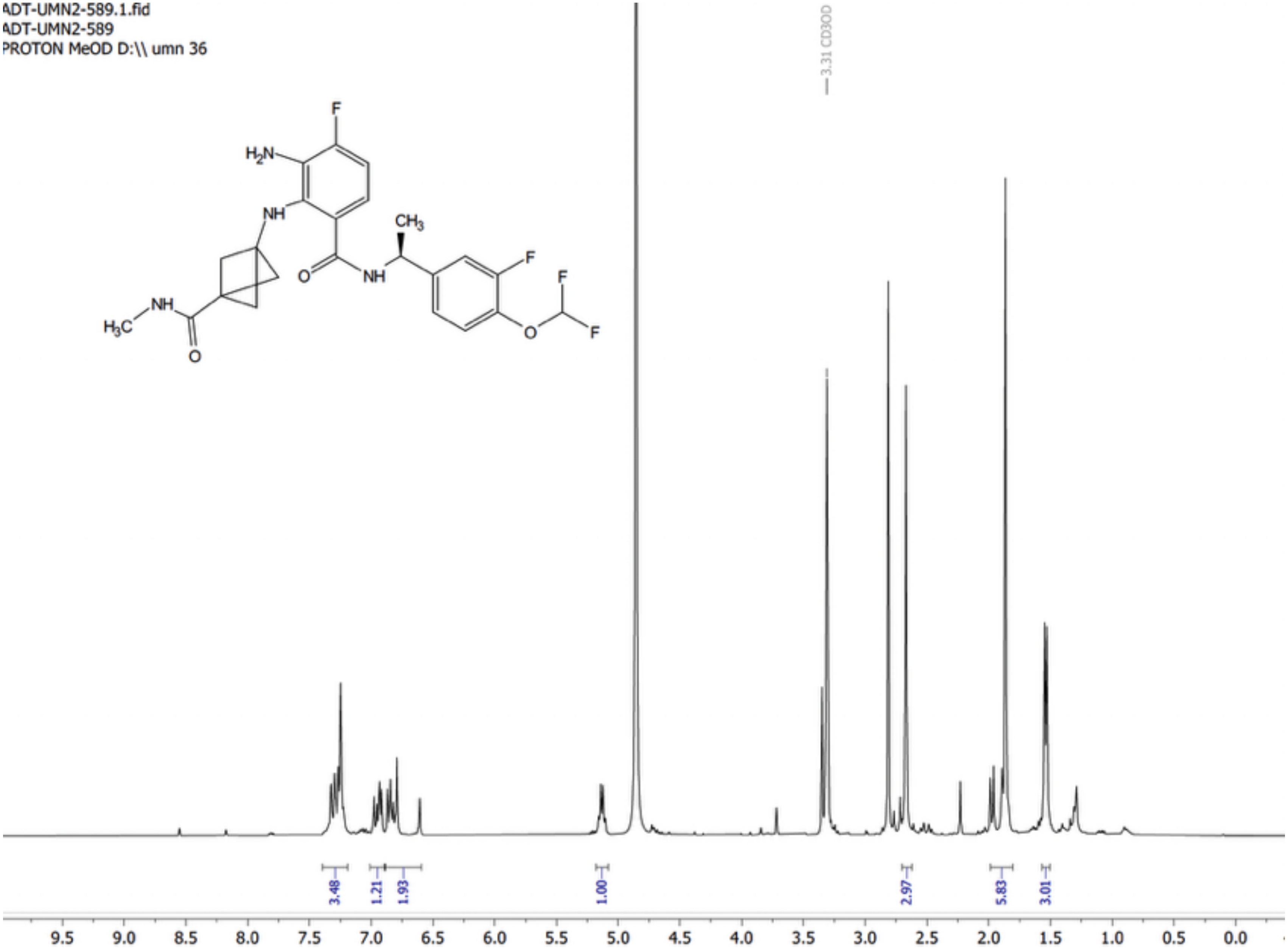

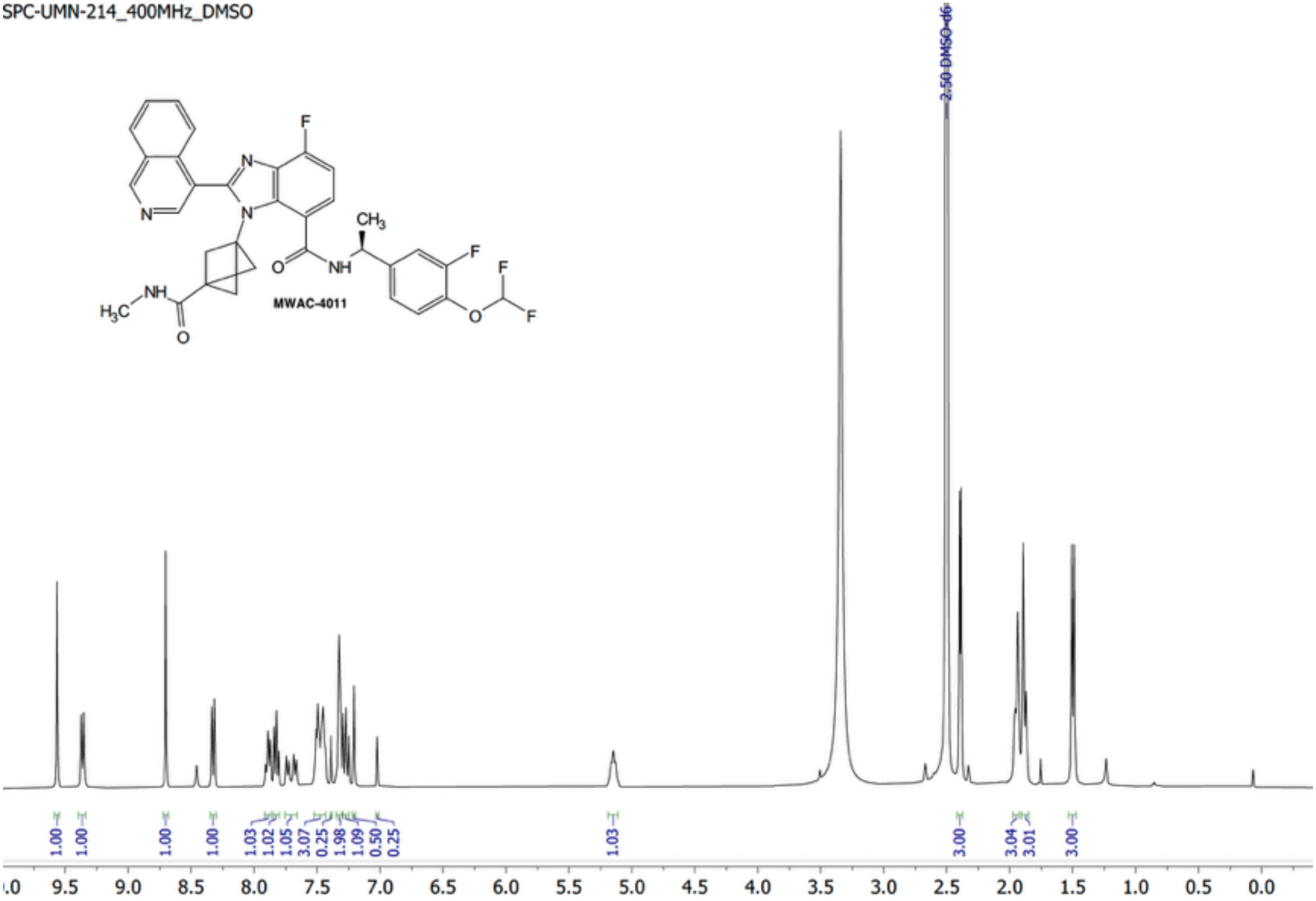

SPC-UMN-214_400MHz_DMSO
F
N
N
N
CH3
O
NH
F
F
F
O
NH
H3C
O
MWAC-4011
2.50 DMSO-d6
1.00
1.00
1.00
1.00
1.03
1.02
1.05
3.07
0.25
1.98
1.09
0.50
0.25
1.03
3.00
3.04
3.01
3.00
.0 9.5 9.0 8.5 8.0 7.5 7.0 6.5 6.0 5.5 5.0 4.5 4.0 3.5 3.0 2.5 2.0 1.5 1.0 0.5 0.0

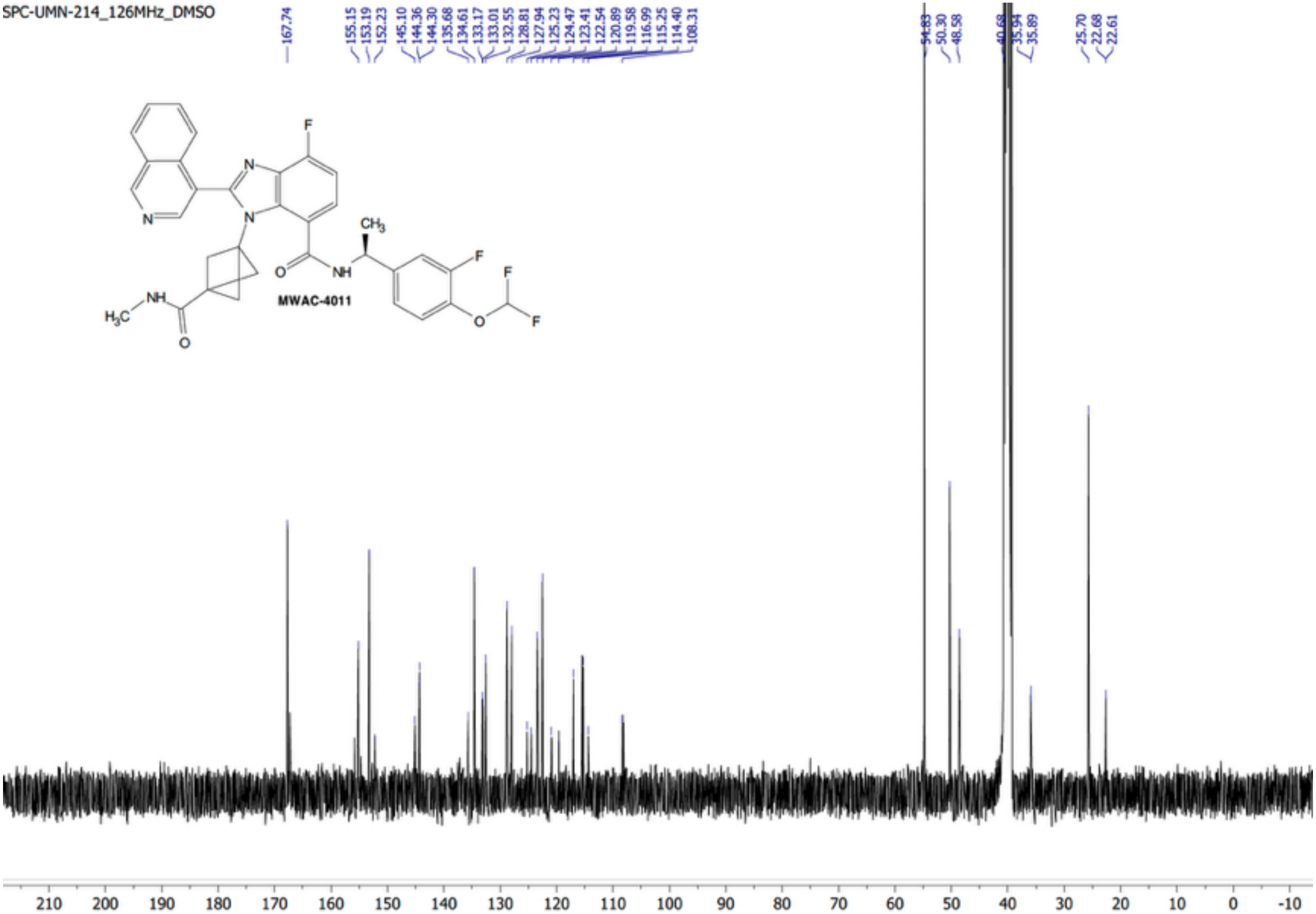

SPC-UMN-214_126MHz_DMSO
167.74
155.15
153.19
152.23
145.10
144.36
144.30
135.68
134.61
133.17
133.01
132.55
128.81
127.94
125.23
124.47
123.41
122.54
120.89
119.58
116.99
115.25
114.40
108.31
54.83
50.30
48.58
40.68
35.94
35.89
25.70
22.68
22.61
F
N
N
N
$CH_3$
O
NH
F
F
O
F
NH
$H_3C$
O
MWAC-4011
210 200 190 180 170 160 150 140 130 120 110 100 90 80 70 60 50 40 30 20 10 0 -10

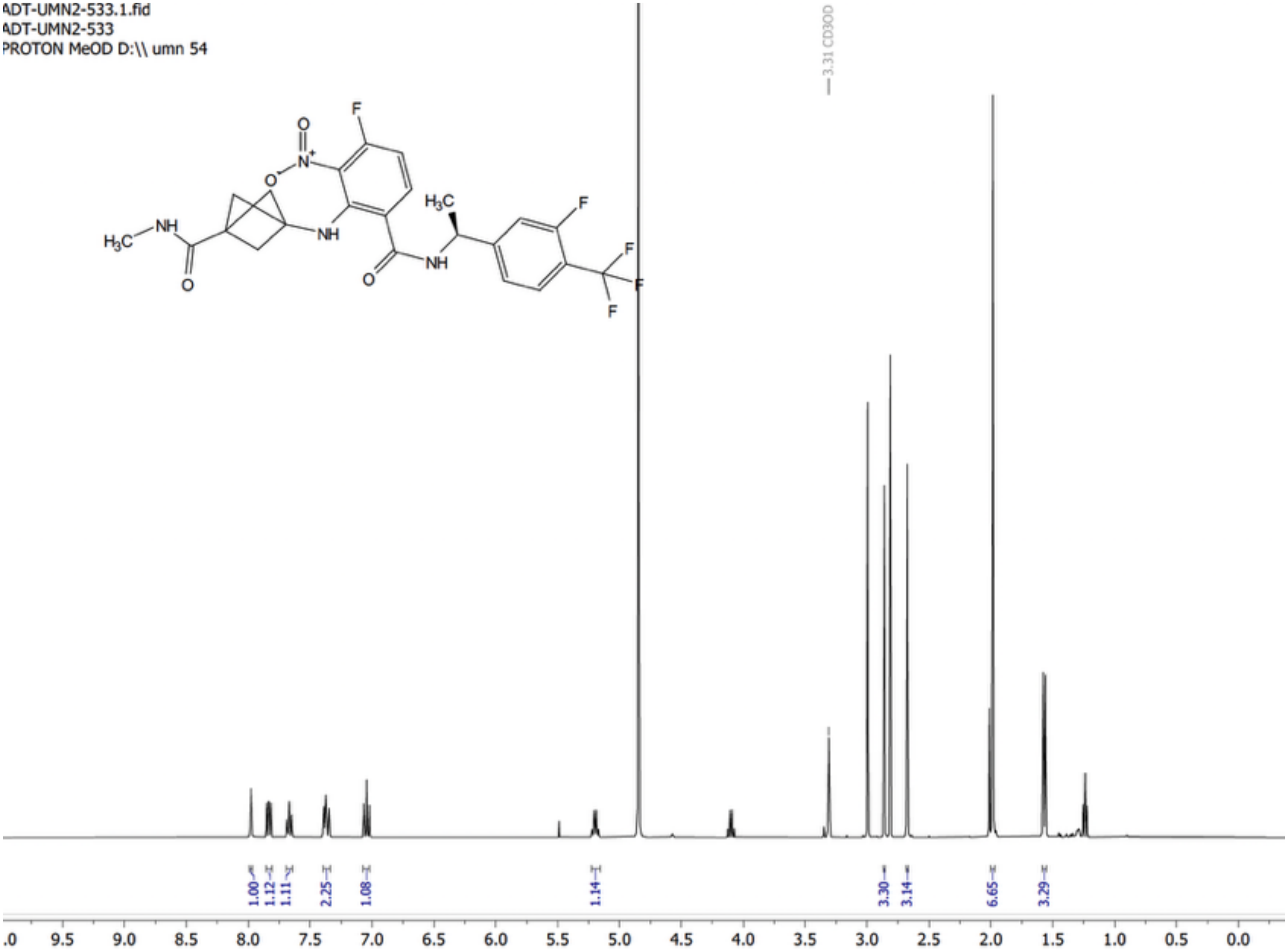

ADT-UMN2-533.1.fid
ADT-UMN2-533
PROTON MeOD D:\\ umn 54
3.31 CD3OD
F
O
N+
O-
H3C
NH
O
NH
O
NH
H3C
F
F
F
F
1.00
1.12
1.11
2.25
1.08
1.14
3.30
3.14
6.65
3.29
.0 9.5 9.0 8.5 8.0 7.5 7.0 6.5 6.0 5.5 5.0 4.5 4.0 3.5 3.0 2.5 2.0 1.5 1.0 0.5 0.0

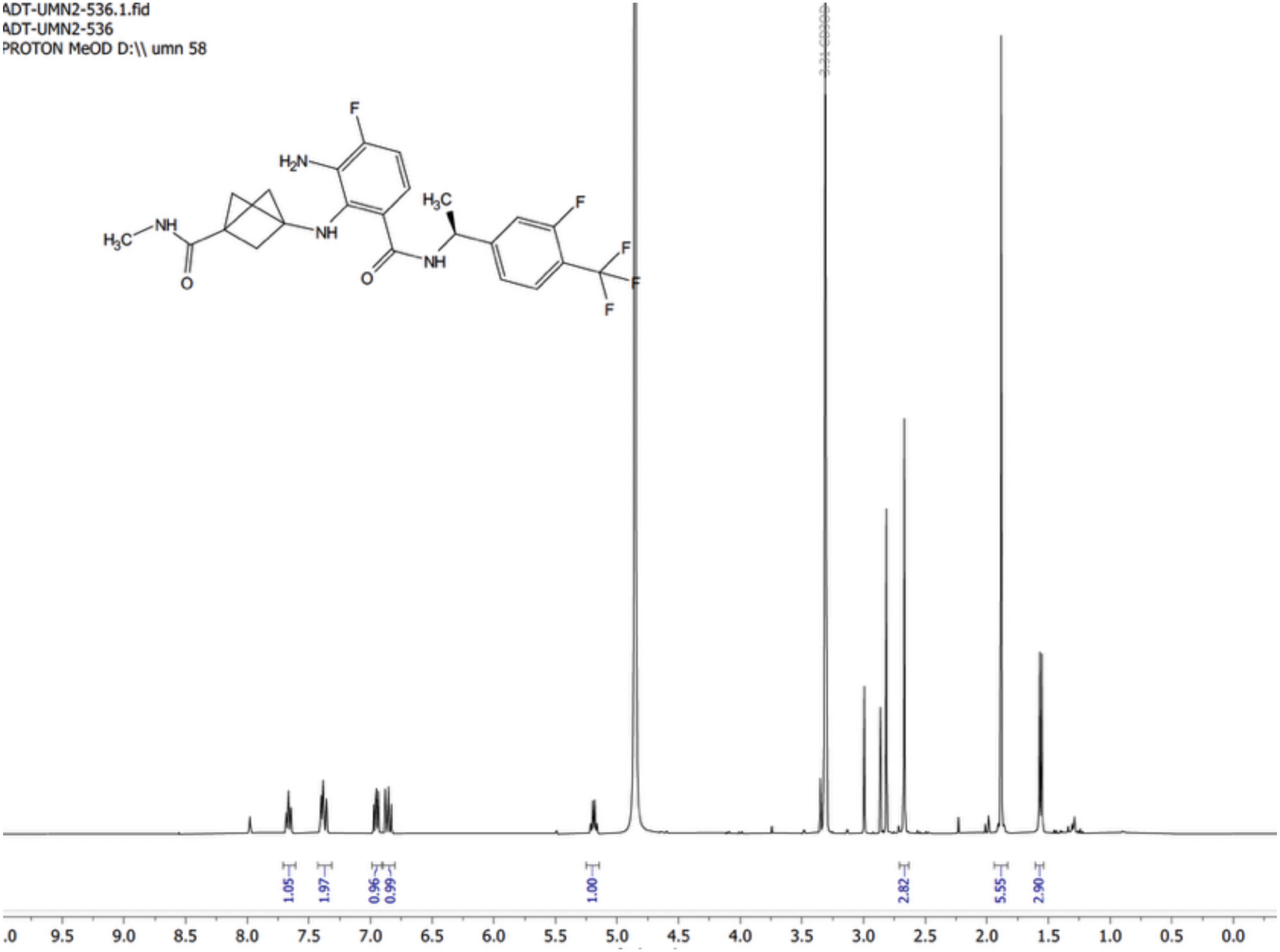

ADT-UMN2-536.1.fid
ADT-UMN2-536
PROTON MeOD D:\\ umn 58
3.31 CD3OD
F
$H_2N$
$H_3C$
NH
O
NH
O
NH
$H_3C$
F
F
F
F
1.05
1.97
0.96
0.99
1.00
2.82
5.55
2.90
.0 9.5 9.0 8.5 8.0 7.5 7.0 6.5 6.0 5.5 5.0 4.5 4.0 3.5 3.0 2.5 2.0 1.5 1.0 0.5 0.0

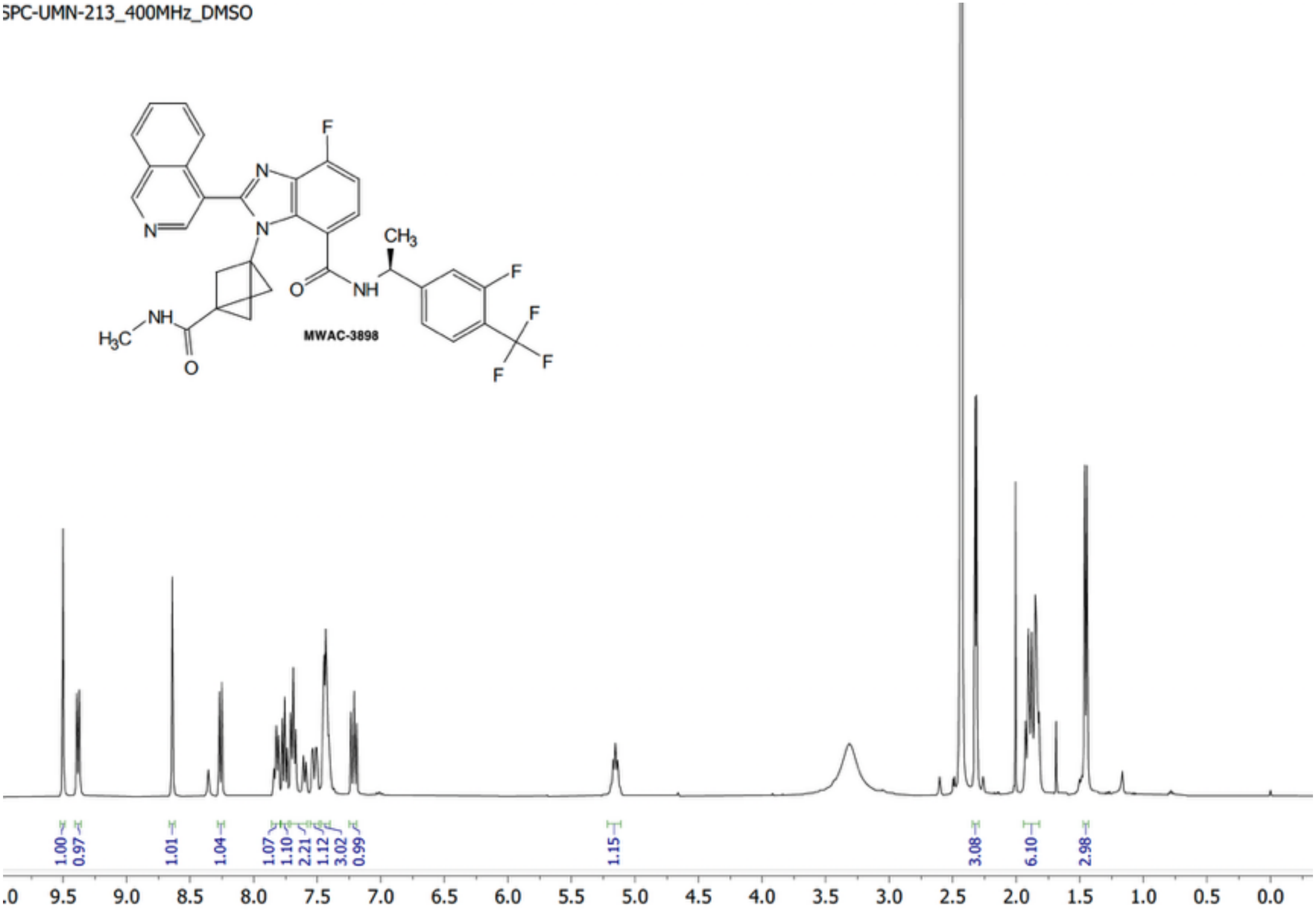

SPC-UMN-213_400MHz_DMSO
F
N
N
N
$CH_3$
O
NH
F
F
F
F
NH
$H_3C$
O
MWAC-3898
1.00
0.97
1.01
1.04
1.07
1.10
2.21
1.12
3.02
0.99
1.15
3.08
6.10
2.98
.0 9.5 9.0 8.5 8.0 7.5 7.0 6.5 6.0 5.5 5.0 4.5 4.0 3.5 3.0 2.5 2.0 1.5 1.0 0.5 0.0

SPC-UMN-219_400MHz_DMSO

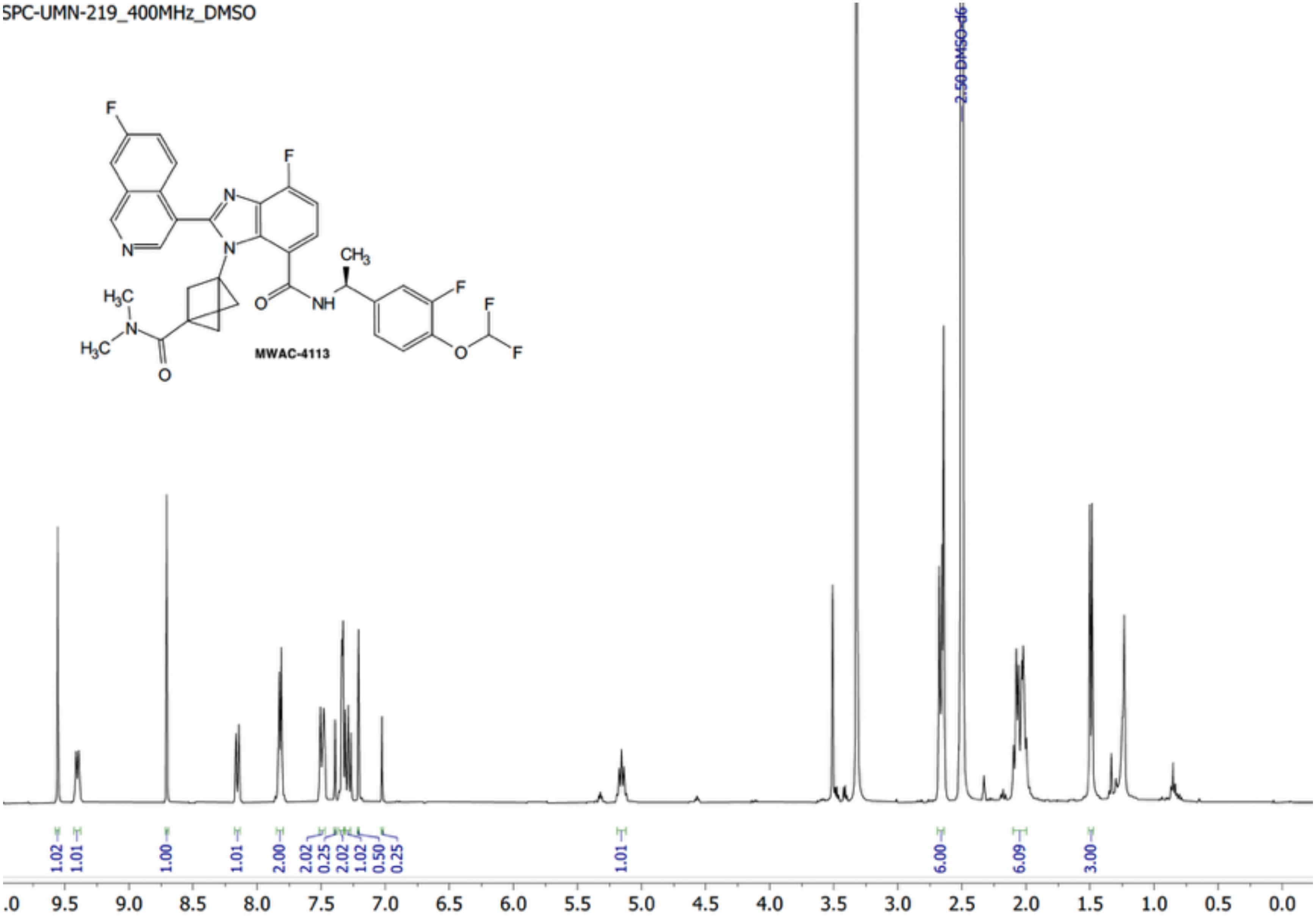

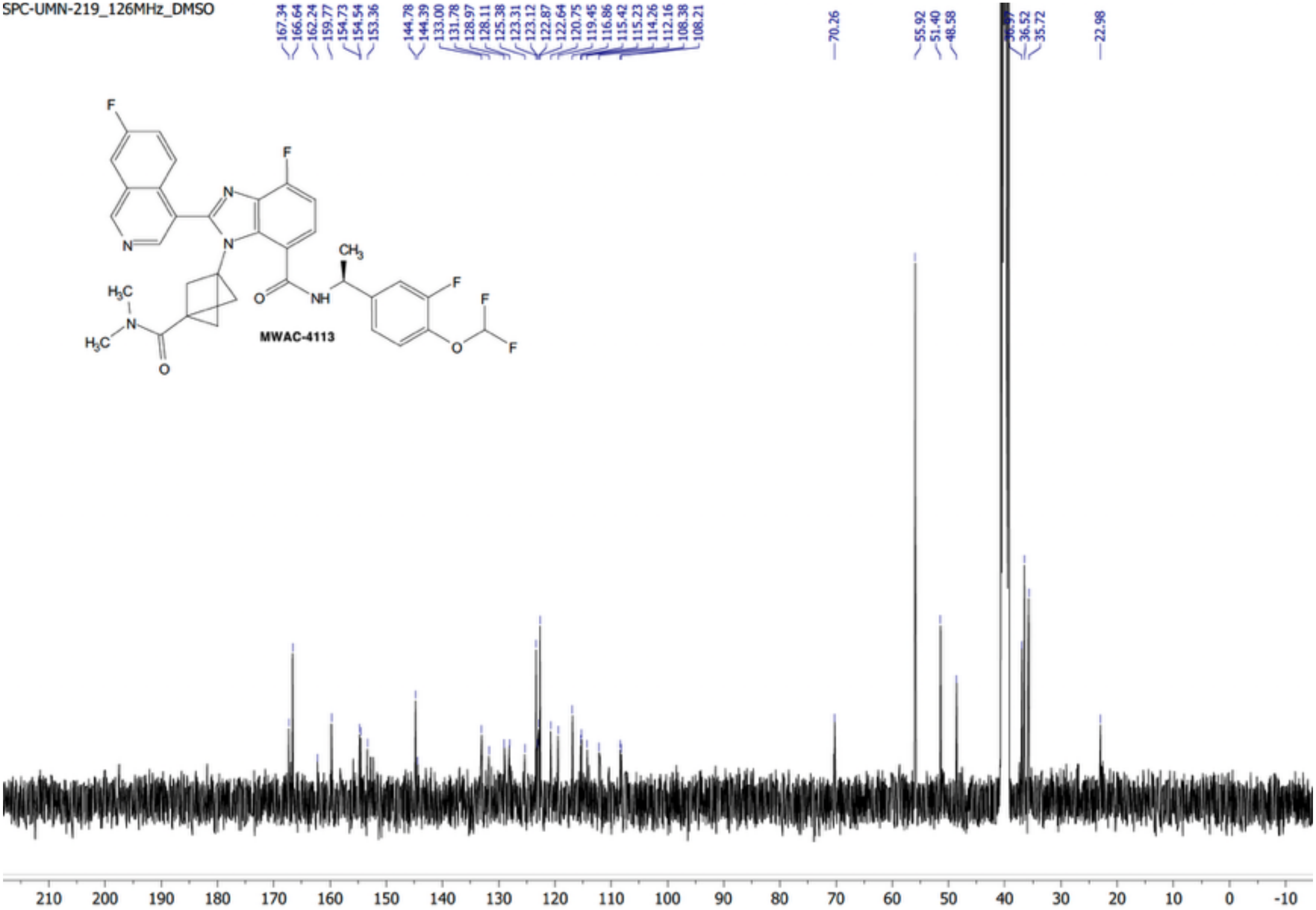

SPC-UMN-219_126MHz_DMSO
167.34
166.64
162.24
159.77
154.73
154.54
153.36
144.78
144.39
133.00
131.78
128.97
128.11
125.38
123.31
123.12
122.87
122.64
120.75
119.45
116.86
115.42
115.23
114.26
112.16
108.38
108.21
70.26
55.92
51.40
48.58
36.97
36.52
35.72
22.98
F
F
N
N
N
$CH_3$
O
NH
F
F
F
O
$H_3C$
N
$H_3C$
O
MWAC-4113
210 200 190 180 170 160 150 140 130 120 110 100 90 80 70 60 50 40 30 20 10 0 -10

SPC-UMN2-220_400MHz_DMSO

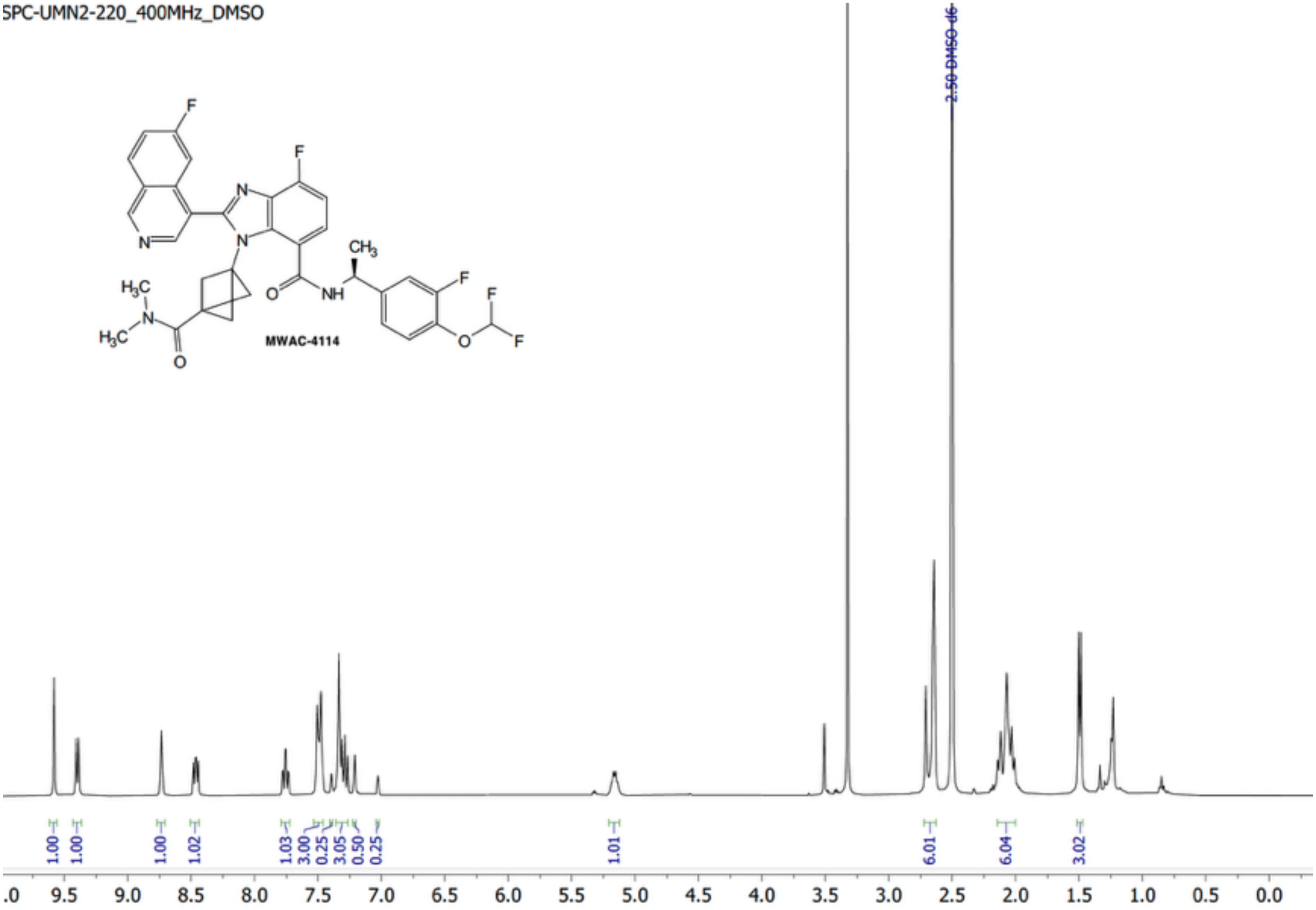

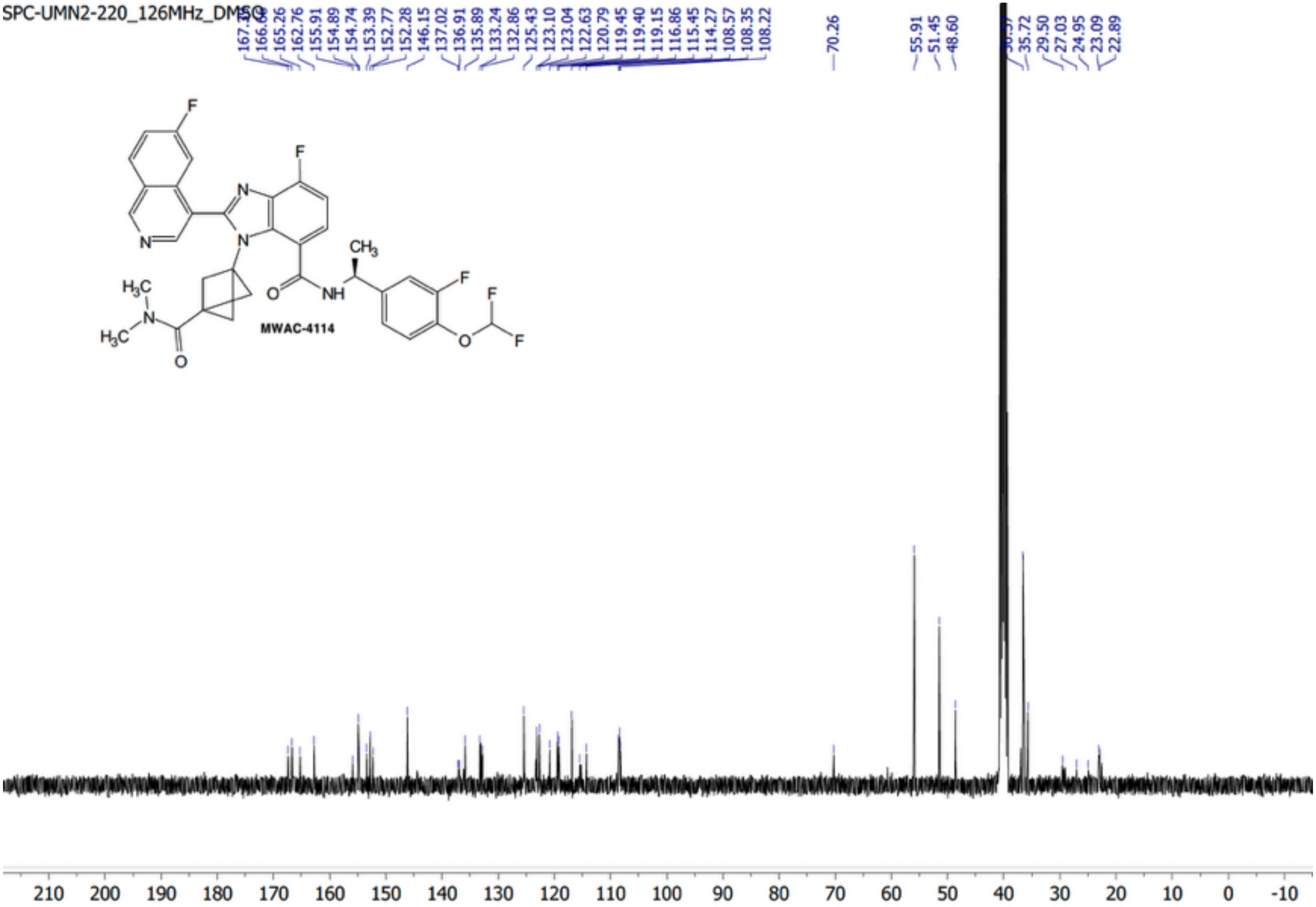

SPC-UMN2-220_126MHz_DMSO
165.26
162.76
155.91
154.89
154.74
153.39
152.77
152.28
146.15
137.02
136.91
135.89
133.24
132.86
125.43
123.10
123.04
122.63
120.79
119.45
119.40
119.15
116.86
115.45
114.27
108.57
108.35
108.22
70.26
55.91
51.45
48.60
36.57
35.72
29.50
27.03
24.95
23.09
22.89
F
F
N
N
N
$CH_3$
O
NH
F
F
F
O
$H_3C$
$H_3C$
N
O
MWAC-4114
210 200 190 180 170 160 150 140 130 120 110 100 90 80 70 60 50 40 30 20 10 0 -10

SPC-UMN-221_400MHz_DMSO

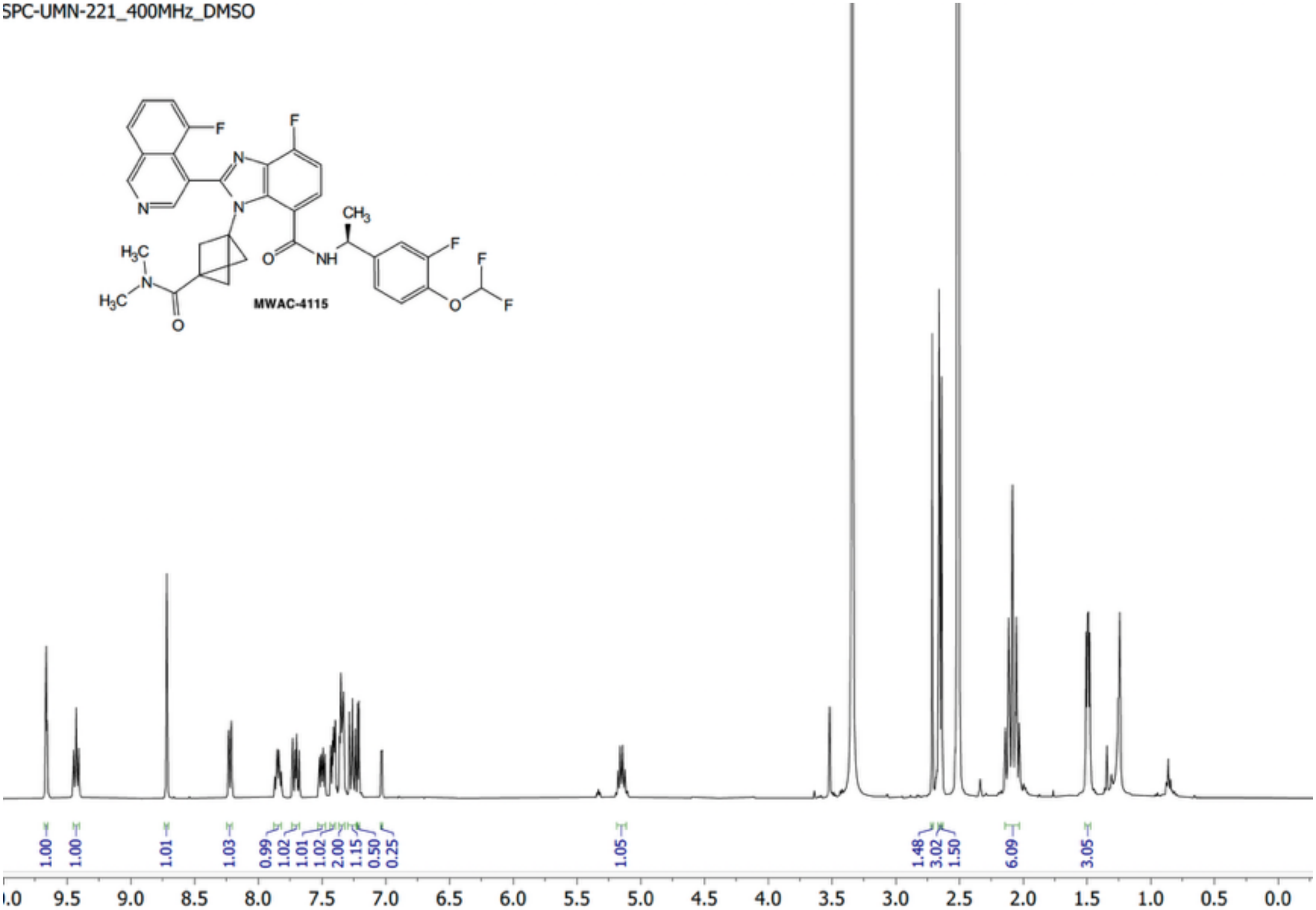

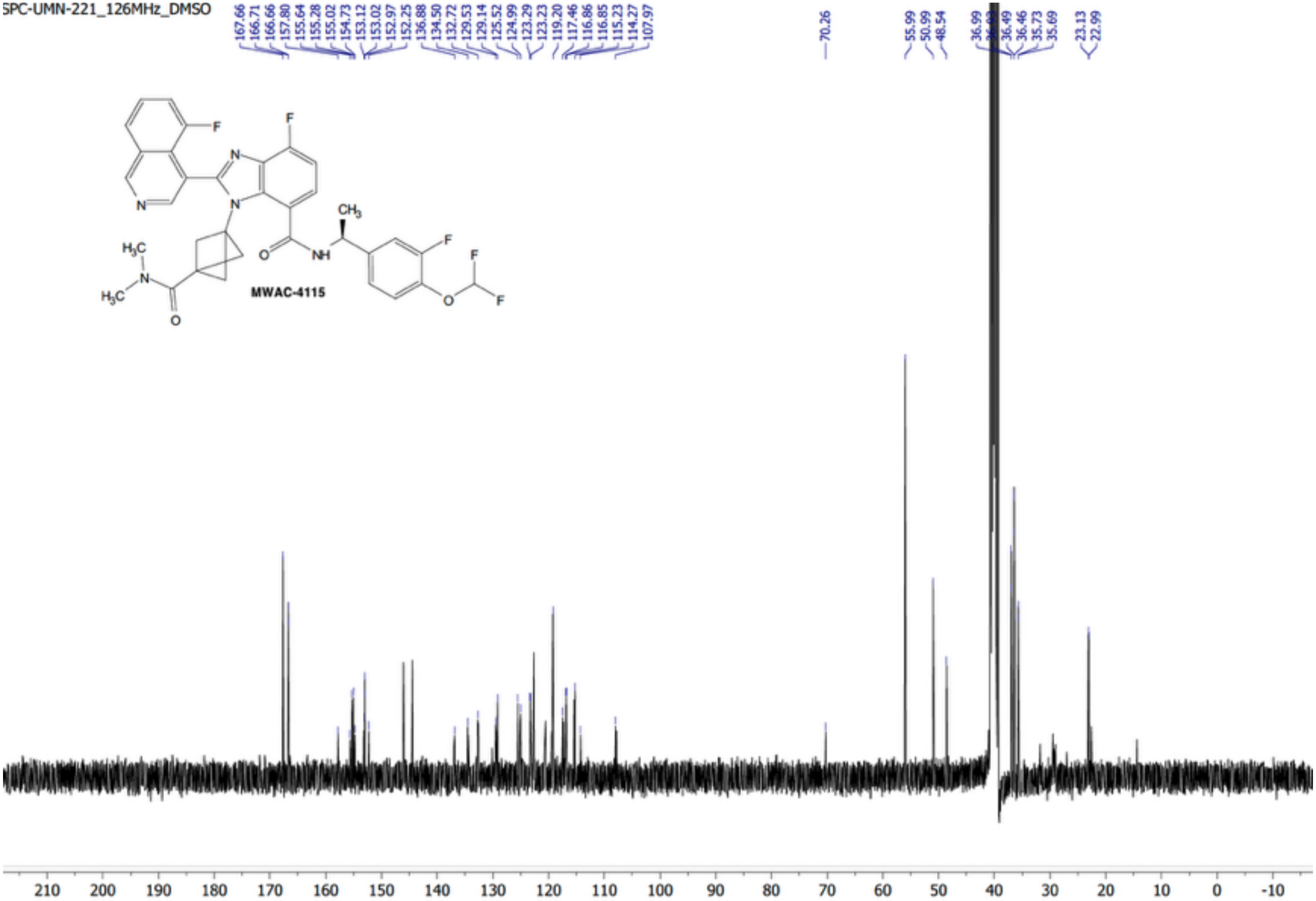

SPC-UMN-221_126MHz_DMSO
167.66
166.71
166.66
157.80
155.64
155.28
155.02
154.73
153.12
153.02
152.97
152.25
136.88
134.50
132.72
129.53
129.14
125.52
124.99
123.29
123.23
119.20
117.46
116.86
116.85
115.23
114.27
107.97
70.26
55.99
50.99
48.54
36.99
36.93
36.49
36.46
35.73
35.69
23.13
22.99
F
F
N
N
N
$CH_3$
O
NH
F
F
F
O
$H_3C$
N
$H_3C$
O
MWAC-4115
210 200 190 180 170 160 150 140 130 120 110 100 90 80 70 60 50 40 30 20 10 0 -10

SPC-UMN-226_400MHz_DMSO

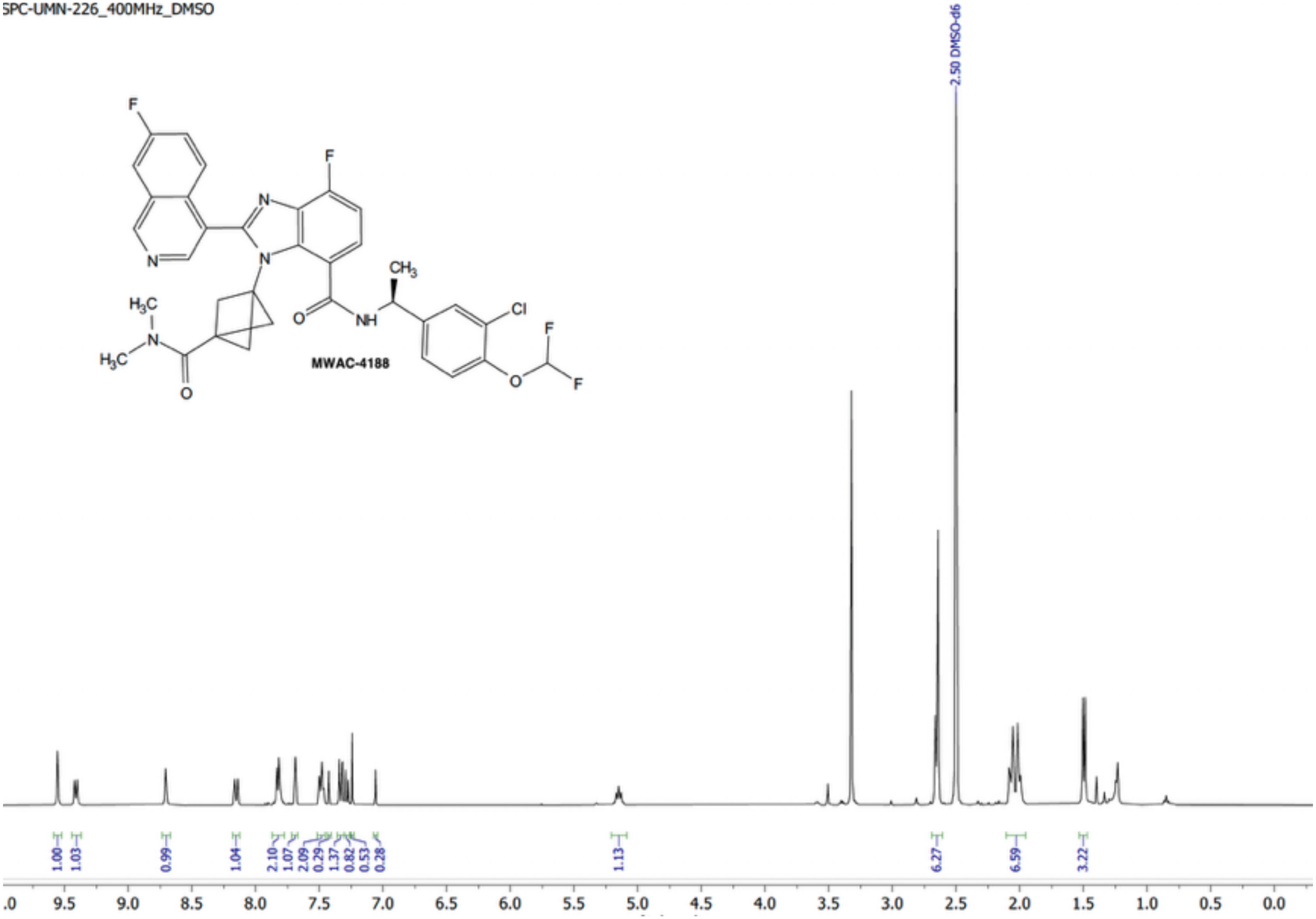

SPC-UMN-226_126MHz_DMSO

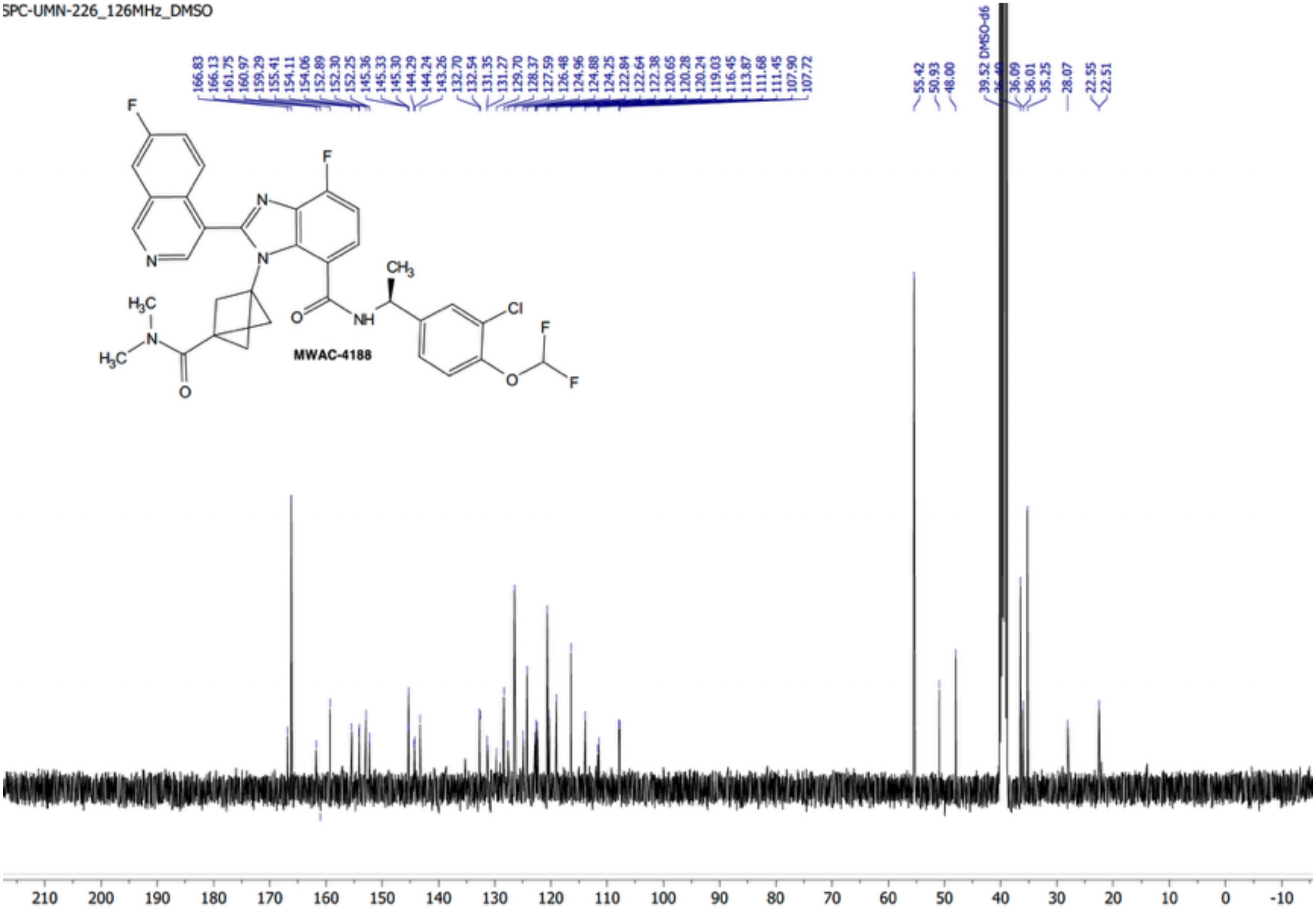

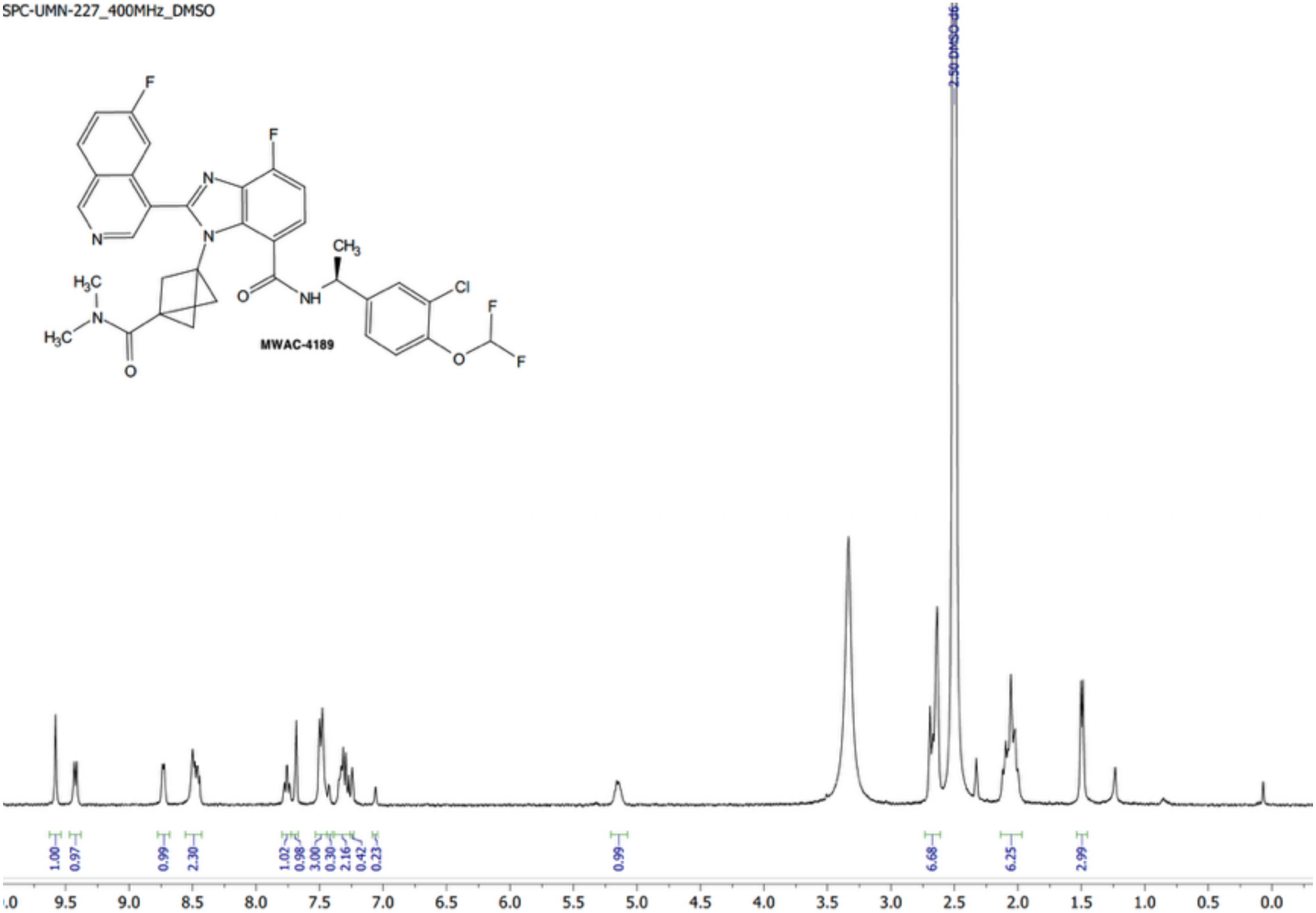

SPC-UMN-227_400MHz_DMSO
F
F
N
N
N
$CH_3$
Cl
F
F
O
NH
O
$H_3C$
$H_3C$
N
O
MWAC-4189
2.50 DMSO-d6
1.00
0.97
0.99
2.30
1.02
0.98
3.00
0.30
2.16
0.42
0.23
0.99
6.68
6.25
2.99
.0 9.5 9.0 8.5 8.0 7.5 7.0 6.5 6.0 5.5 5.0 4.5 4.0 3.5 3.0 2.5 2.0 1.5 1.0 0.5 0.0

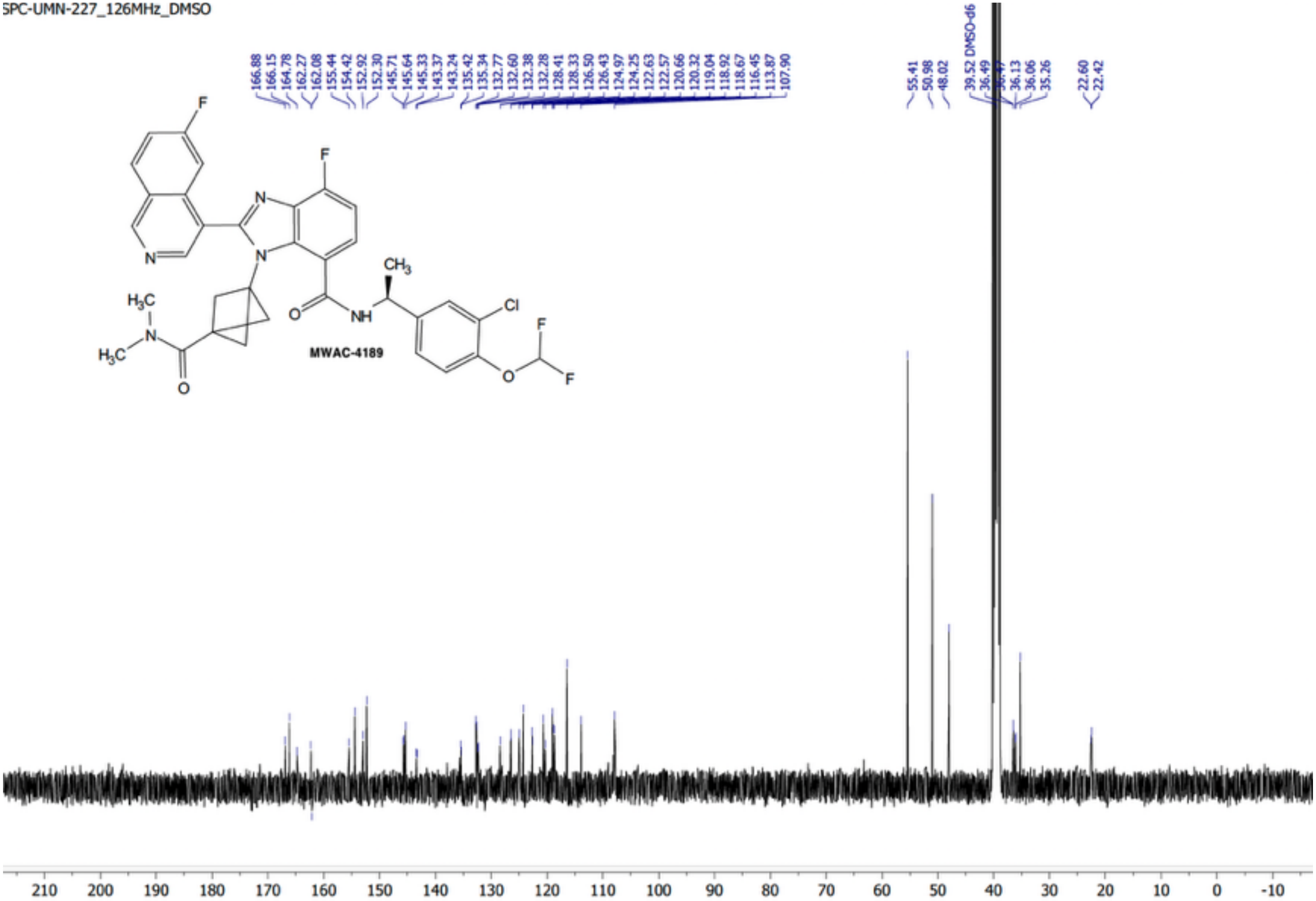

SPC-UMN-227_126MHz_DMSO
166.88
166.15
164.78
162.27
162.08
155.44
154.42
152.92
152.30
145.71
145.64
145.33
143.37
143.24
135.42
135.34
132.77
132.60
132.38
132.28
128.41
128.33
126.50
126.43
124.97
124.25
122.63
122.57
120.66
120.32
119.04
118.92
118.67
116.45
113.87
107.90
55.41
50.98
48.02
39.52 DMSO-d6
36.49
36.47
36.13
36.06
35.26
22.60
22.42
F
F
N
N
N
$CH_3$
O
NH
Cl
F
F
O
$H_3C$
N
$H_3C$
O
MWAC-4189
210 200 190 180 170 160 150 140 130 120 110 100 90 80 70 60 50 40 30 20 10 0 -10

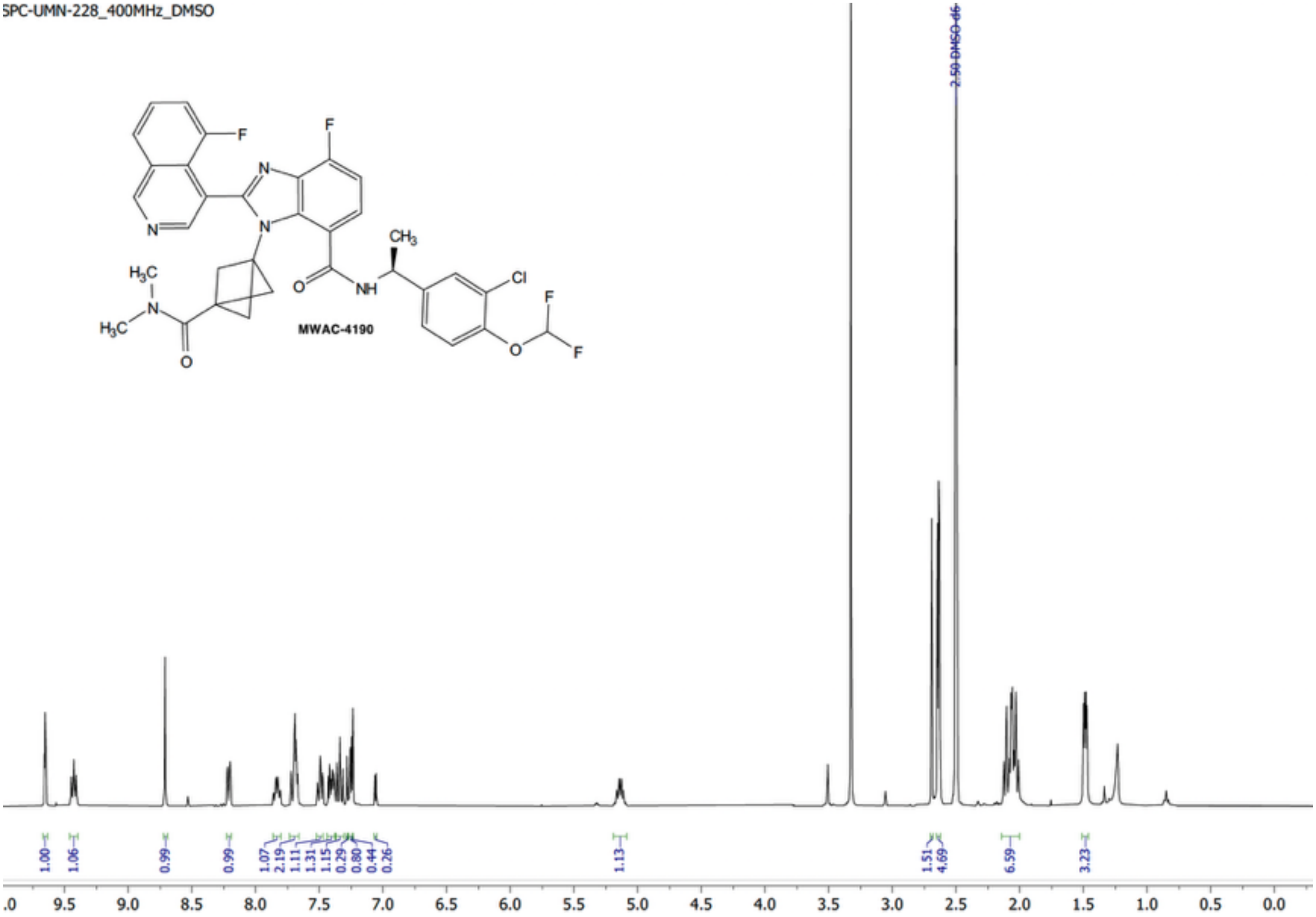

SPC-UMN-228_400MHz_DMSO
F
F
N
N
N
$CH_3$
O
NH
Cl
F
F
O
$H_3C$
N
$H_3C$
O
MWAC-4190
2.50 DMSO-d6
1.00
1.06
0.99
0.99
1.07
2.19
1.11
1.31
1.15
0.29
0.80
0.44
0.26
1.13
1.51
4.69
6.59
3.23
.0 9.5 9.0 8.5 8.0 7.5 7.0 6.5 6.0 5.5 5.0 4.5 4.0 3.5 3.0 2.5 2.0 1.5 1.0 0.5 0.0

SPC-UMN-228_126MHz_DMSO

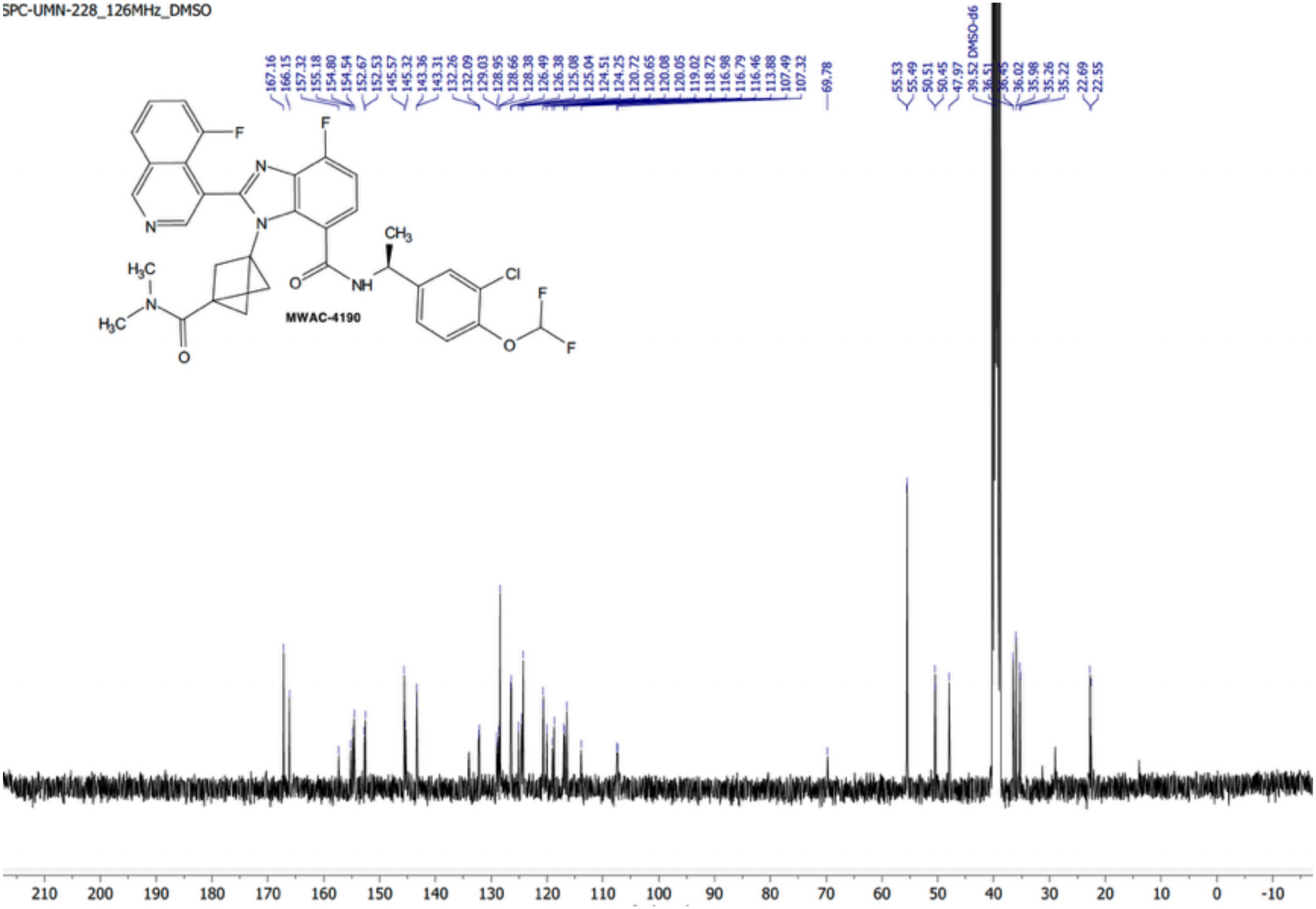
